# A stage-resolved proteomic atlas of developing human muscle identifies COL6A6 as an instructive niche component that supports PAX7⁺ progenitors

**DOI:** 10.64898/2026.12.09.771539

**Authors:** Devin E. Gibbs, Kilian Mazaleyrat, Daniel Helzer, Victor Gutierrez-Garcia, Michael Torres, Mohammad H. Afsharinia, Maxwell McCabe, Jamie Fitzgerald, Valérie Allamand, Kristen M. Stearns, Rachel Thompson, Kirk C. Hansen, April D. Pyle, Rachelle H. Crosbie

**Author notes:** Lead contact: Rachelle H. Crosbie, Ph.D., Department of Integrative Biology and Physiology, University of California, Los Angeles, 610 Charles E. Young Drive East, Los Angeles, CA 90095. Correspondence (A.D.P.), (R.H.C.).

## Abstract

Human skeletal muscle development includes a late fetal wave of myofiber formation that is not represented in the conventional two-wave model of mouse myogenesis. How the developing human muscle extracellular matrix contributes to myogenesis is poorly understood. Here, we combined quantitative proteomics, imaging of human tissues spanning gestational weeks 5 to 24 and postnatal muscle, decellularized myoscaffolds, and fetal myogenic progenitor assays. Proteomic analysis revealed stage-dependent matrisome remodeling and identified COL6A6 (COL6A6) as enriched in late fetal human muscle and reduced in adult tissue. Imaging localized COL6A6 to PAX7-positive developmental territories, select fetal myofibers, and the developing T-tubule network. COL6A6 was present in fibers with morphology consistent with tertiary myogenesis and persisted in juvenile muscle. Fetal and adult myoscaffolds differentially influenced progenitor differentiation. In culture, COL6A6 maintained PAX7 expression and limited MYOG expression under proliferative conditions, while supporting myotube formation and retention of PAX7-positive cells under differentiation conditions. These findings identify COL6A6 as a developmentally regulated matrix protein associated with human myofiber formation and progenitor maintenance. The staged proteome and matrisome reported here provide a quantitative reference for the composition of the developing human muscle matrix.

**Highlights:**

- Human muscle ECM is remodeled across embryonic, fetal, and postnatal stages
- Human Fetal and adult myoscaffolds differentially influence progenitor differentiation
- COL6A6 marks MYH7+ fibers, late fetal fibers, and developing T-tubules
- COL6A6 retains PAX7+ cells while permitting myotube formation

**In Brief:** Gibbs *et al*. define the proteome and matrisome of developing human skeletal muscle and identify COL6A6 as a developmentally regulated protein associated with tertiary fibers, T-tubule development, and maintenance of PAX7-positive progenitors.

## Introduction

Animal models have provided foundational insights into the molecular and cellular mechanisms governing skeletal muscle development. Early events including somite formation, sequential activation of myogenic regulatory factors, and the differentiation and fusion of skeletal muscle progenitors, are broadly conserved between humans and commonly studied vertebrate models. However, important differences emerge as human development progresses. Mouse myogenesis is generally described as occurring through two waves that generate primary and secondary myofibers (Venuti *et al*., 1995). In humans, several morphological studies from the 1980s described a third wave beginning at approximately 17–18 weeks of gestation, during which emerges a population of myogenic progenitors that generate distinct tertiary myotubes (Draeger *et al*., 1987; Ecob-Prince *et al*., 1989; Fidziańska, 1980). These tertiary myotubes become highly abundant in late fetal muscle. These fibers display morphological and myosin heavy-chain expression patterns that distinguish them from earlier primary and secondary myotubes. Importantly, this third wave becomes the most abundant of muscle fibers and contributes heavily to the final size of the muscle, overtaking the primary and secondary fibers during the final trimester. This understudied and highly debated third wave may carry implications for human-specific muscle disease and regeneration not recapitulated in model animals. Despite its potential importance, this later human developmental wave has received limited molecular or visual investigation for several decades.

Skeletal muscle progenitor cells (SMPCs) establish embryonic and fetal muscle during development, whereas satellite cells (SCs) maintain and regenerate skeletal muscle postnatally (Xi *et al*., 2020). Both populations express the myogenic transcription factor PAX7. In mature skeletal muscle, SCs are in a quiescent state and reside in the SC niche, between the sarcolemma and the basal lamina (Mauro, 1961; Yin *et al*., 2013). Upon muscle injury, SCs activate and proliferate, and most of the progeny down-regulate PAX7 and fuse to repair the damaged fibers, while a subset maintains their PAX7 and replenishes the stem-cell pool. Using single-cell RNA sequencing, we previously defined five transcriptionally distinct developmental stages spanning embryonic, fetal, and postnatal myogenesis (Xi *et al*., 2020). We subsequently demonstrated by functional engraftment that a portion of skeletal muscle progenitors from later fetal (stage 4) and postnatal (stage 5) muscle re-enter quiescence and retain PAX7 expression *in vivo* (Hicks *et al*., 2023). Interestingly, at Stage 4, most SMPCs downregulate PAX7 and fail to occupy the SC niche as efficiently as adult SCs. Despite these insights, two questions remain undefined, and the first is how a subset of fetal SMPCs preserves progenitor identity while the surrounding tissue continues to generate myofibers. The second is which molecular mechanisms drive the transition from SMPCs and fetal myofibers into mature SCs and postnatal myofibers.

One underexplored aspect of human developmental myogenesis is the extracellular matrix (ECM). The ECM is a dynamic network of secreted proteins that organizes tissue architecture and regulates cellular processes such as cell adhesion, migration, proliferation, signaling, and cell fate (Villena & Brandan, 2004; Helzer *et al*., 2024). In mice, collagen V maintains SC quiescence (Baghdadi *et al*., 2018), while loss of collagen VI impairs self-renewal and regeneration after injury (Urciuolo *et al*., 2013; Motohashi & Asakura, 2014). Satellite cells remodel their own basal lamina upon activation, and deposition of laminin-α1 and laminin-α5 into the niche is required for satellite cell expansion and self-renewal (Rayagiri *et al*., 2018). In zebrafish, the fibronectin-to-laminin transition in the myotome is required for normal muscle morphogenesis (Jenkins *et al*., 2016). Mis-localized or mis-expressed ECM proteins, such as in Duchenne muscular dystrophy, contribute to SC dysfunction (Kodippili & Rudnicki, 2023), and we have demonstrated that laminin scarring in dystrophic myoscaffolds directly impairs stem cell function (Stearns-Reider *et al*., 2023). However, the composition and spatial organization of the developing human skeletal muscle ECM remain undefined, in part a consequence of the limited availability of human tissue of defined gestational age. How developmental changes in this environment regulate human SMPC identity, and how its components influence human developmental myogenesis, are unknown.

Importantly, the gaps in understanding human specific developmental myogenesis and ECM composition constrain the ability to generate effective human developmental models. Many human developmental myogenesis models are inferred from animal studies or optimized to resemble mouse myogenesis models, despite evidence of the two systems being divergent (Boldrin et al, 2010, Bareja et al, 2014). Additionally, matrices used to study human myogenesis *in vitro* are generally optimized for attachment, proliferation, or fusion rather than to mimic the structure or composition of the human developmental SMPC/SC niche (Chaturvedi *et al*. 2015, Grefte *et al*. 2016). Consequently, human *in vitro* models may generate multinucleated myotubes without recapitulating the cellular, structural, and temporal progression of human development. Human pluripotent stem cell-derived, organoid, and engineered skeletal muscle models are all intended to recapitulate human development. Defining the composition and function of the human developmental muscle niche is therefore essential to build in vitro models that reproduce human myogenesis and to determine which mechanisms identified in animals apply to humans.

Here, we present an integrated analysis of human skeletal muscle development using embryonic and fetal tissues spanning gestational weeks 5–24 and postnatal juvenile and adult muscle. This study represents the first developmental stage resolved visual and proteomic investigation of human embryonic and fetal skeletal muscle development. Using quantitative mass spectrometry, we define the proteome and matrisome of developing human muscle in alignment with the transcriptional stages we previously established (Xi *et al*., 2020). Human ECM-derived myoscaffolds further demonstrate that fetal and adult muscle matrices exert markedly different effects on Stage 4 SMPCs, establishing that developmental ECMs are functionally distinct.

From these analyses, we identify COL6A6 as a developmentally regulated component that increases from embryonic into fetal myogenesis, is enriched during Stage 4 (late fetal), and declines substantially in adult muscle. High-resolution fluorescent imaging reveals that COL6A6 localizes to regions of PAX7-positive progenitor development, the basal lamina of specific developing myofibers, and the developing myofiber T-tubule network. It is associated with all developing tertiary fibers, and persists in all juvenile postnatal fibers. This provides molecular and visual evidence for a third wave of human myogenesis, and aligns with the morphological finding that most postnatal muscle arises from tertiary fibers.

Functionally, COL6A6 preserves PAX7-positive identity and limits premature differentiation under proliferative conditions. Under differentiation conditions, it permits myotube formation while retaining a large residual PAX7-positive population. COL6A6 emerges as a developmentally timed niche component that sustains a PAX7⁺ progenitor pool while permitting myotube formation, a balance well suited to the late fetal phase, when new myofibers form alongside a reserve of progenitors. These data suggest that COL6A6 helps resolve a central problem of fetal myogenesis: how to build new myofibers while keeping a progenitor reserve for the satellite cell pool.

## Results

### Stage-specific myoscaffolds differentially regulate fusion and PAX7 retention in human fetal SMPCs

We first reanalyzed our human developmental scRNA-seq dataset and the myogenic stages we defined previously (Xi *et al*., 2020) to examine ECM and ECM-associated gene expression in SMPCs and SCs. Both populations displayed dynamic, stage-specific expression of collagens, laminins, integrins, and other ECM-associated molecules (Figures S1A–S1C). These transcriptional shifts suggested developmental ECM remodeling as a potential regulator of stage-specific SMPC behavior and fate.

Native ECM complexity is difficult to reproduce in culture, and we instead used decellularized tissue scaffolds, which retain structural and biochemical features of the endogenous matrix (DeQuach *et al*., 2010) and which we have applied to dystrophic muscle (Stearns-Reider *et al*., 2023). We generated stage-specific human skeletal muscle ECM scaffolds (myoscaffolds) from quadriceps tissue spanning the transcriptionally defined stages of human myogenesis (Figure 1A) to test whether ECM developmental stage influences SMPC fate.

**Figure 1.**
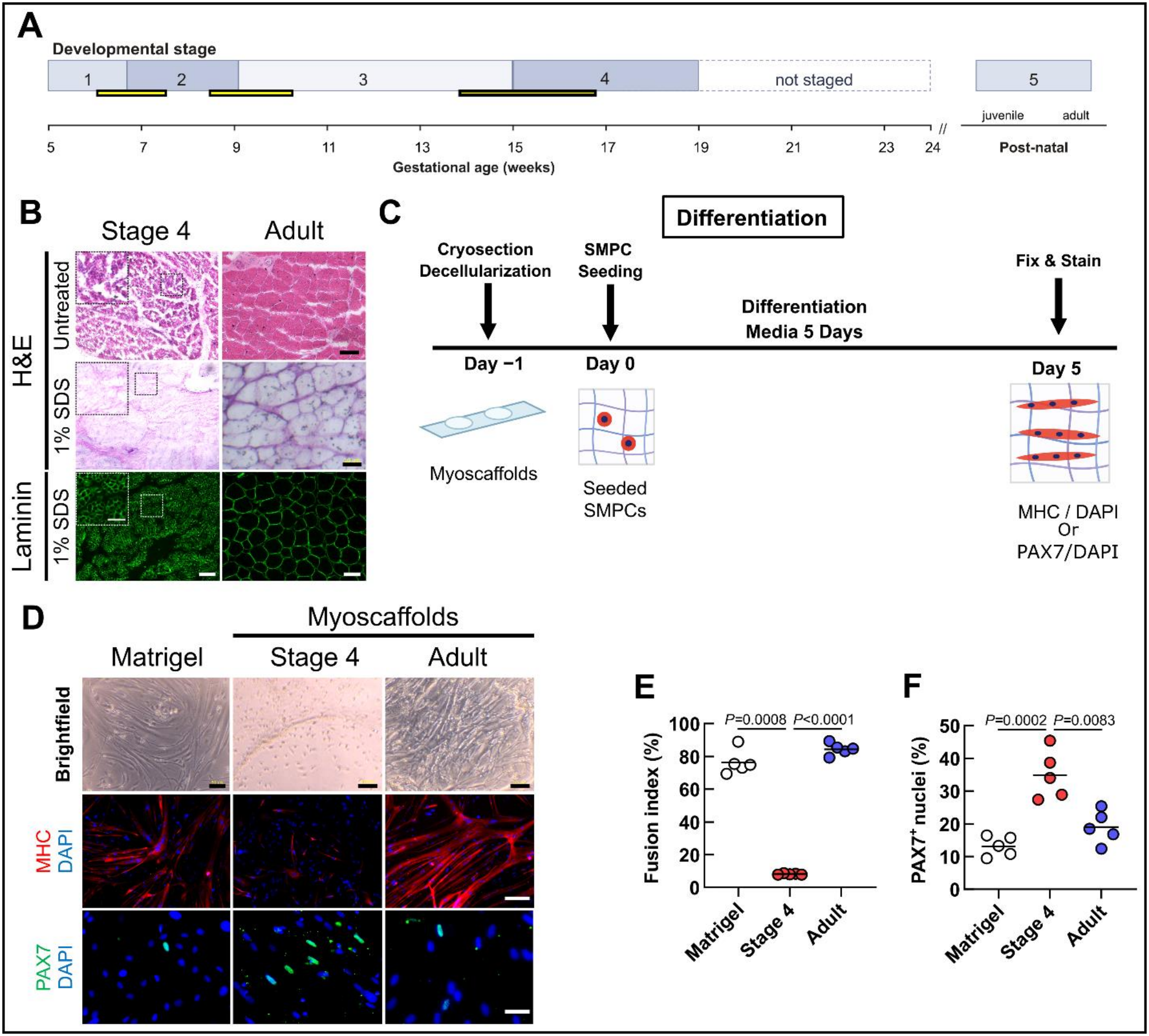
Stage 4 myoscaffolds maintain SMPC PAX7 expression and suppress myogenic fusion. (A) Schematic of transcription based developmental stages of myogenesis lined up with gestational age. Yellow bars denote where transcriptional profiles overlap. (B) Representative images of hematoxylin and eosin (H&E) staining and immunofluorescence laminin staining performed on myoscaffolds from Adult human and Stage 4 human cryosections that were decellularized with 1% SDS. Non-decellularized muscle sections were used as controls. Laminin staining is of decellularized myoscaffolds. Scale bar, 100 μm. (C) Schematic of cell-ECM culture assays. (D) Representative images of Stage 4 human SMPCs cultured on human adult myoscaffolds, human stage 4 myoscaffolds, and matrigel following 5 days in fusion media. Top, representative brightfield images of nonfixed differentiating SMPCs following 5 days of fusion on human adult myoscaffolds, matrigel, and human stage 4 myoscaffolds. Middle, representative immunofluorescence images staining for Myosin Heavy Chain (red) and DAPI (blue). Scale bar, 50 μm. Bottom, representative immunofluorescence images staining for PAX7 (green) and DAPI (blue). Scale bar, 20 μm. (E) Fusion index (% of nuclei within MYH+ cells ≥3 nuclei/total nuclei) (N=5 per condition, ANOVA with Tukey’s test, *p<0.05). (F) Percentage of nuclei that maintain PAX7 expression following 5 days in fusion media (N=5 per condition, ANOVA with Tukey’s test, *p<0.05).

We adapted our mouse myoscaffold decellularization protocol (Stearns-Reider *et al*., 2023) to generate human myoscaffolds directly in culture wells. Transverse cryosections were placed in LN₂-cooled 48-well plates, dried for 2 h, and treated with 1% SDS. 30-min SDS treatment efficiently decellularized adult Stage 5 tissue while preserving the ECM (Figure 1B). In contrast, the 30-min removed both cellular material and ECM from early fetal Stages 1–3 and left only sparse residual ECM in late fetal Stage 4 tissue. SDS time-course experiments revealed that even 5 min of treatment removed both cells and ECM from Stages 1–3 and caused substantial ECM degradation in Stage 4. A 3-minute treatment effectively decellularized Stage 4 tissue while preserving ECM structure, confirmed by laminin staining (Figure 1B). We were able to generate intact myoscaffolds from Stages 4 and 5, but not from Stages 1–3, revealing a marked developmental difference in ECM detergent susceptibility.

To test whether ECM stage affects SMPC behavior, we cultured isolated Stage 4 fetal SMPCs for 5 days in N2-supplemented differentiation medium on Matrigel, Stage 4 myoscaffolds, or Stage 5 myoscaffolds (Figure 1C). MYH and DAPI staining revealed robust myotube formation on Stage 5 myoscaffolds but minimal fusion on Stage 4 myoscaffolds (Figures 1D and 1E). Fusion on Stage 4 ECM was significantly lower than on Matrigel or Stage 5 ECM.

Skeletal muscle progenitors isolated from tissue rapidly downregulate PAX7 *in vitro* (Gilbert *et al*., 2010). We next tested whether ECM stage also affects progenitor maintenance. After 5 days in differentiation medium, Stage 4 myoscaffolds retained PAX7-positive cells at nearly twice the frequency observed on Stage 5 myoscaffolds or Matrigel (Figures 1D and 1F). These results demonstrate Stage 4 ECM reduces differentiation and increases maintenance of a PAX7-positive progenitor-like state.

### Stage-resolved proteomics defines a coordinated transition from embryonic growth programs to fetal contractile and metabolic maturation

To identify the matrix components associated with the Stage 4 phenotype, we performed label-free quantitative mass spectrometry across the five human developmental stages. Stages 1 and 2 comprised whole limb bud or developing limb, since discrete muscle was not yet identifiable at these stages. Quadriceps was isolated for Stages 3 to 5. This approach enabled proteome-wide analysis from embryogenesis (Week 5) to mature postnatal muscle.

We first analyzed the total proteome to define global developmental changes. Principal component analysis separated the samples by stage, with substantial overlap between Stages 2 and 3 (Figure S2A). Stage 5 was separated from all prenatal clusters along PC1, indicating that the adult proteome differs from the prenatal proteome more than the prenatal stages differ from one another.

The 50 most differentially abundant proteins based on ANOVA further distinguished prenatal Stages 1–4 from adult Stage 5 (Figure S2B). Adult-enriched proteins included MYOZ3, FABP3, and PFKM, consistent with mature sarcomeric and metabolic functions. Proteins enriched in prenatal samples included PAK2, SEPT9, LRP1, PDIA4, and FBL, proteins associated with growth, membrane synthesis and repair, stress responses, and rRNA processing.

Interestingly, MCM5, a DNA helicase involved in replication, was highly expressed in Stages 1–3 but drastically downregulated by Stage 4 and further downregulated in Stage 5, which would be consistent with the attenuation of proliferation as differentiation and maturation occur.

To better resolve the proteomic transitions within prenatal development, we reanalyzed Stages 1–4 independently of Stage 5 (Figure S2C). Stage 1 was enriched for chromatin regulators, including CREBBP, KDM3B, AKAP8, EHMT1, and RCOR2. Stage 4 was enriched for contractile and calcium-handling proteins, including CASQ2, TNNI2, TPM4, and MYL6B, and contained increased PFKM. Increased PFKM suggests the emergence of metabolic process associated with mature muscle. Stages 2 and 3 demonstrated intermediate, transitioning profiles.

PLS-DA similarly separated Stage 1 from Stage 4, with Stages 2 and 3 forming a partially overlapping intermediate group (Figure S2D). VIP analysis identified APOBEC2, TNNI2, and HSPB2 among the strongest contributors to prenatal stage separation (Figure S2E). Histone variants H1-1, H1-2, and H2AZ1 peaked in Stages 2–3 and declined by Stage 4, consistent with dynamic chromatin remodeling during fetal muscle maturation.

Correlation analysis identified proteins that progressively increased across embryonic and fetal development (Figure S2F). These included contractile and calcium-handling proteins (MYL6B, CASQ2, TNNI2, and TMOD1), PFKM, APOBEC2, and structural regulators (SYNE1, BIN1, and NES). Together, these data define a coordinated shift from embryonic growth-associated programs to fetal contractile, metabolic, and structural maturation.

### Matrisome remodeling across prenatal development identifies COL6A6 as the most consistently increasing core matrisome protein

To identify ECM components associated with the Stage 4 myoscaffold phenotypes, we next analyzed the matrisome composition across developmental stages. We first quantified the proportional composition of the core matrisome across Stages 1–5 (Figures 2A, 2E, 2I, and 2M), combining Stages 2 and 3, given the strong overlap of their proteomic profiles. Collagens comprised 55.2% of the Stage 1 core matrisome, compared with 25.4% glycoproteins and 19.4% proteoglycans. In Stages 2/3, collagen decreased to 41.8%, while glycoproteins and proteoglycans increased to 33.2% and 25.0%, respectively. Stage 4 contained 44.7% collagens, 29.2% glycoproteins, and 26.1% proteoglycans. In Stage 5 muscle, collagens again predominated at 52.3%, with glycoproteins and proteoglycans representing 21.5% and 26.2%.

**Figure 2.**
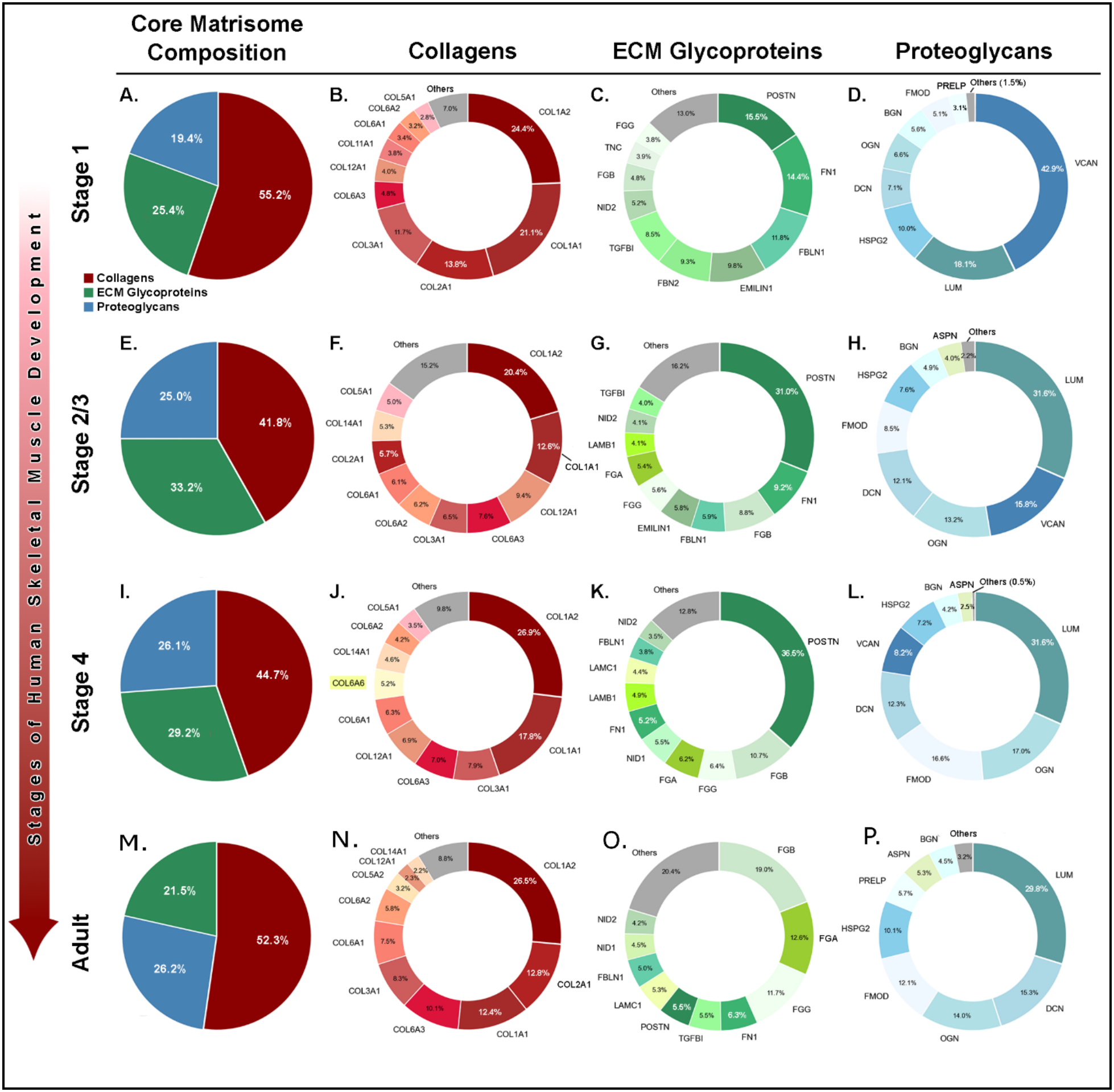
Stage-specific core matrisome composition percentage. (A, E, I, M) Circle graphs depict the proportional composition of core matrisome categories, collagens (red), glycoproteins (green), and proteoglycans (blue), across developmental Stages 1 through 5. Stages 2 and 3 were merged due to expression similarity. (B–D, F–H, J–L, N–P) Circle Graphs depict proportional abundance of each protein in each category and depict the ten most abundant ECM proteins per category at each stage. COL6A6 is highlighted in yellow.

Analysis of the ten most abundant collagens, glycoproteins, and proteoglycans at each stage further resolved stage-specific matrix composition (Figures 2B–2D, 2F–2H, 2J–2L, and 2N–2P). COL1A1 and COL1A2 were the most prevalent collagen chains throughout development, and COL3A1 consistently ranked among the most abundant. The remaining collagen composition varied by stage, indicating remodeling of the collagen network during muscle maturation.

POSTN and FN1 were consistently among the most abundant ECM glycoproteins. Laminins were absent from the ten most abundant Stage 1 glycoproteins and were detected at later stages. LAMB1 was prominent in Stages 2/3, LAMB1 and LAMC1 in Stage 4, and LAMC1 in adult muscle. These changes indicate progressive remodeling of basement membrane-associated glycoproteins during fetal development.

Proteoglycan composition also changed across stages, and VCAN accounted for 42.9% of Stage 1 proteoglycan abundance, then decreased progressively and was no longer among the ten most abundant proteoglycans in adult muscle. LUM remained consistently abundant, representing approximately 30% of proteoglycans in Stages 2/3, 4, and 5. DCN, OGN, and HSPG2 were also consistently detected, although their relative abundance varied with development.

We next performed pairwise differential abundance analysis between stages and identified stage-specific matrisomal protein abundances across the pre-natal developmental stages. The largest differences between ECM protein abundances occurred between Stages 1 and 4 (Figure 3A). Stage 1 was enriched for PLXNB2, and VCAN, whereas Stage 4 was enriched for DPT, LAMA2, LAMA5, FMOD, and COL6A6. Intermediate profiles in Stages 2 and 3 indicate progressive ECM remodeling during human muscle development.

**Figure 3.**
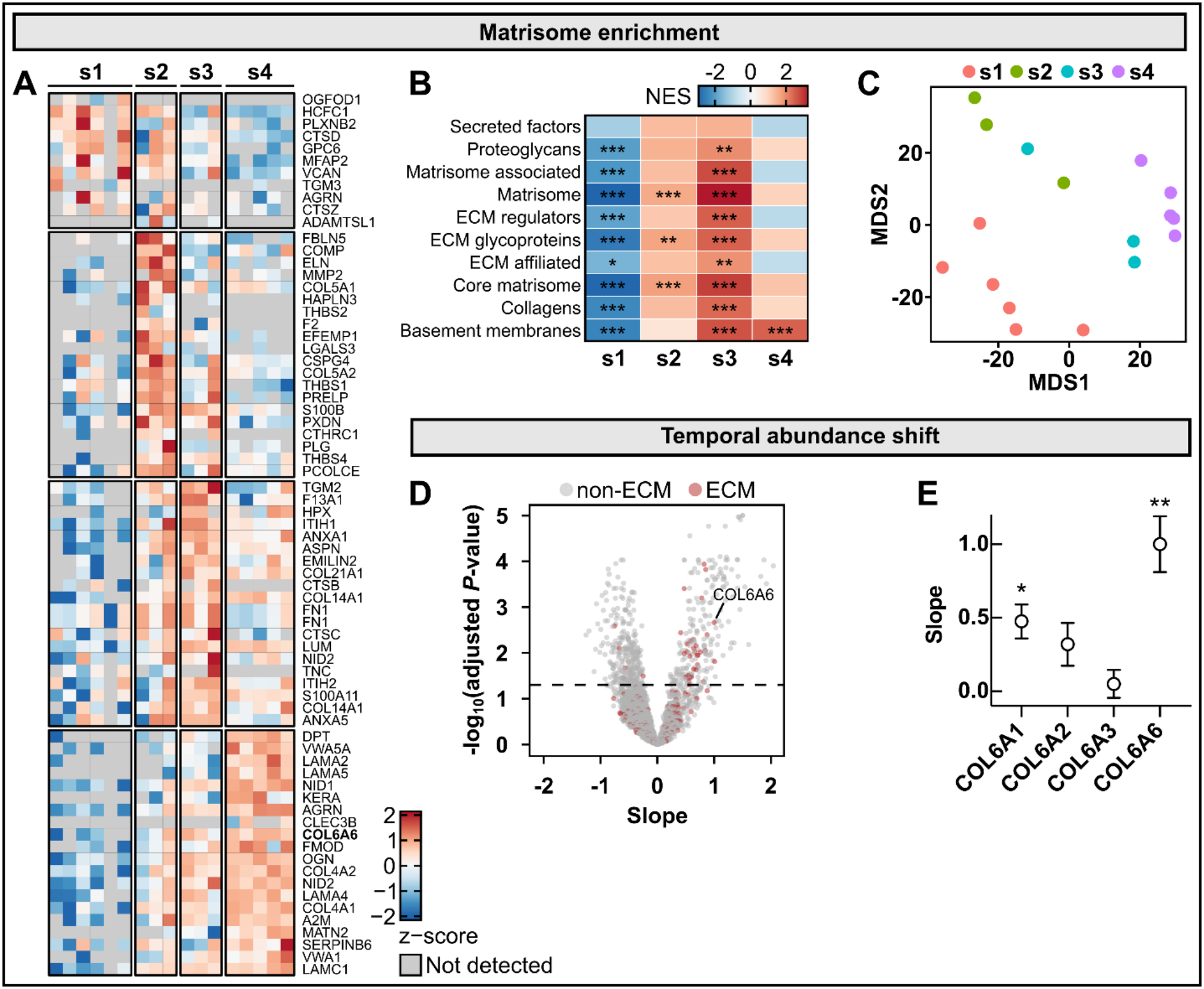
Stage-resolved matrisome proteomics identifies COL6A6 as a top upregulated protein across developmental stages. (A) Heatmap of z-scored matrisomal protein abundances across developmental stages 1–4 (s1–s4); gray cells indicate proteins not detected in that sample. (B) Normalized enrichment scores (NES) for NABA matrisome gene sets across developmental stages 1–4. (C) Multidimensional scaling (MDS) plot of samples based on distances calculated in proDA, colored by developmental stage. (D) Volcano plot of the regression coefficient (slope) versus –log10(adjusted P-value) for all proteins across stages 1–4, with ECM proteins highlighted in red; COL6A6 is labeled. (E) Regression coefficient (slope ± SE) across stages 1–4 for each collagen VI chain. *P < 0.05, **P < 0.01, ***P < 0.001.

To assess shifts in ECM functional classes, we performed gene set enrichment analysis (GSEA) using the NABA matrisome gene sets (Naba *et al*., 2012). We found matrisome depletion in stage 1 (negative NES), enrichment emerging at stage 2 (Matrisome, Core matrisome, ECM glycoproteins), and a peak at stage 3 across most gene sets, including collagens, proteoglycans, and ECM regulators. By stage 4, only basement membrane remained significantly enriched (Figure 3B).

Multidimensional scaling (MDS) of proDA-derived sample distances separated samples by developmental stage along a chronological trajectory, with stages 1 and 4 most widely separated and stages 2 and 3 intermediate (Figure 3C).

As the late fetal matrix best preserved PAX7⁺ cells, we searched for matrix proteins whose abundance increases progressively across developmental stages. To identify the ECM protein that elicits the PAX7 retention phenotype in our myoscaffold experiments, we searched for proteins whose abundance shifts significantly with each developmental stage. We performed linear regression analysis across developmental stages 1-4. The results were visualized using a volcano plot of the regression slopes versus their corresponding –log10 adjusted P-values, highlighting proteins that consistently increased or decreased with each developmental stage. ECM proteins that consistently increased included COL6A6, FMOD and DPT, where GPC6, FN1, and VCAN consistently decreased (Figure 3D).

Comparing Stage 4 and Stage 5 matrisomes revealed that their matrisomes were compositionally distinct from each other. COL6A6, FBN1, VCAN, and NID1 were among the proteins enriched in Stage 4 relative to adult muscle (Figure S3A).

Across all multi-stage analysis, COL6A6 displayed the most consistent Stage 4 association. COL6A6 was enriched in Stage 4 across all analyses and ranked among the ten most abundant collagens only at Stage 4 (Figure 2J). While several matrisomal proteins exhibited significant positive trajectories during myogenesis, COL6A6 had a regression coefficient near 1(adjusted P = 0.0022), demonstrating a steep and consistent increase across development and identifying it as a candidate for further investigation (Figure 3E).

To assess the effects of collagen VI on SMPCs, we isolated Stage 4 fetal SMPCs using ERBB3 and NGFR, which we previously established as markers of an embryonic and early fetal progenitor (Hicks *et al*., 2018; Xi *et al*., 2020; Hamer and Rossi, 2025). Cells were cultured for 5 days in N2-supplemented differentiation media on Matrigel, collagen VI containing all chains, collagen V, or Fibronectin. collagen V was included for its established role in adult satellite cells, and Fibronectin for its common use in other culture systems. Immunostaining for Myosin Heavy Chain, PAX7, and DAPI revealed reduced fusion on collagen VI and Fibronectin, and nearly complete absence of fusion on collagen V compared to Matrigel (Figure S3B-C). Notably, collagen VI supported PAX7 expression at nearly double the frequency of Matrigel, whereas the other conditions supported minimal to no PAX7+ retention (Figures S3D).

### Collagen VI α6 adopts a striated intracellular distribution restricted to MYH7-positive fibers in stage 4 muscle

Collagen VI (ColVI) is a component of the skeletal muscle basement membrane and endomysium that assembles into beaded microfibrils. Canonical collagen VI monomers contain α1, α2, and α3 chains encoded by COL6A1, COL6A2, and COL6A3. The monomers undergo dimerization and tetramerization before secretion and extracellular microfibril assembly (Cescon *et al*., 2015, Di Martino *et al*., 2023).

More recently, additional collagen VI chains, α4, α5, and α6, have been identified. These three chains are hypothesized to be able to potentially substitute for α3 in heterotrimers with α1 and α2. These long chains share a short triple helix and multiple VWA domains but differ in their C-terminal domains. (Fitzgerald *et al*., 2008). Mutations in the collagen VI α1 to α3 chains lead to neuromuscular disorders such as Ullrich congenital muscular dystrophy, Bethlem myopathy, and myosclerosis myopathy (Gualandi *et al*.,2009, Briñas *et al*., 2010, Merlini *et al*.,2008), however, the function of COL6A6 in human skeletal muscle remains unknown.

Proteomic comparison of fetal Stage 4 and postnatal Stage 5 muscle revealed significantly greater abundance of COL6A6 in Stage 4 and minimal abundance in Stage 5 (Figure 4A).

**Figure 4.**
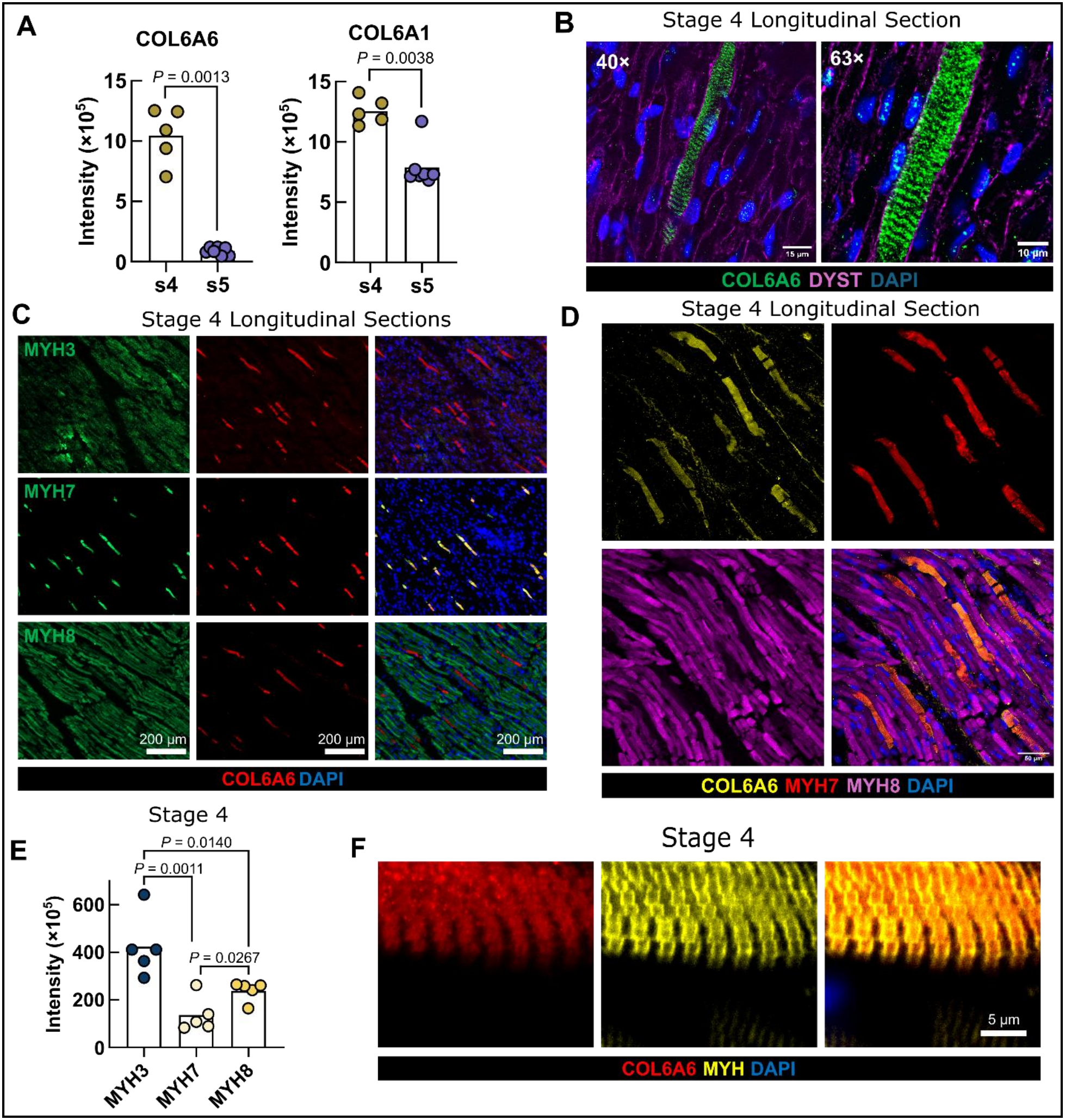
COL6A6 is highly expressed in Stage 4 fetal skeletal muscle and displays a unique intracellular pattern in MYH7⁺ fibers. (A) Quantitative proteomics demonstrates significant enrichment of COL6A6 in Stage 4 fetal skeletal muscle compared to minimal expression in Stage 5 adult tissue. COL6A1 is also enriched in Stage 4 however it is still abundant in Stage 5. (B) Longitudinal co-staining with dystrophin reveals that COL6A6 displays a highly organized, striated intracellular pattern within a subset of Stage 4 fibers. COL6A6 (green) Dystrophin (Magenta) DAPI (Blue), Scale bar left panel = 15 μm right panel = 10 μm (C) Co-staining for COL6A6 and Myosin Heavy Chain (MYH) isoforms (MYH3, MYH7, MYH8). MYH (green) COL6A6 (red) DAPI (blue), scale bar, 200 μm (D) Triple labeling with MYH8 and MYH7 confirms the specificity of striated COL6A6 expression to MYH7⁺ fibers. COL6A6 (yellow) MYH7 (red) MYH8 (magenta) DAPI (blue). scale bar, 50 μm (E) Proteomic intensity of MYH3, MYH7, and MYH8 during Stage 4. One-way ANOVA and Tukey’s test, *p<0.05 (F) High-resolution confocal imaging reveals that COL6A6 and MYH7 striations are offset, with COL6A6 localized in alternating bands between MYH7-positive sarcomeric regions. COL6A6 (red) MYH (yellow) DAPI (blue). scale bar, 5 μm

Immunostaining of transverse muscle sections revealed that collagen VI α1 to α3 localized to the myofiber basement membrane in both Stage 4 and Stage 5 muscle, as expected. COL6A6 localization differed from that of canonical collagen VI and was undetectable in Stage 5 but appeared intracellularly within many Stage 4 fibers (Figure S4A). High-magnification confocal imaging of longitudinal sections co-stained with dystrophin, confirmed that COL6A6 was expressed intracellularly in a subset of myofibers and was highly organized in a striated pattern (Figure 4B).

To assess if this intracellular pattern had any fiber-type specificity, we co-stained Stage 4 longitudinal sections for COL6A6 along with different isoforms of MYH. Striated COL6A6 expression was observed in MYH7-positive fibers, whereas the surrounding COL6A6-negative fibers expressed MYH8. Low MYH3 expression was detected broadly across all fibers (Figure 4C). Triple labeling with COL6A6, MYH8 and MYH7 confirmed that the striated COL6A6 expression occurred only in MYH7-positive fibers (Figure 4D). Our proteomics analysis was consistent with these immunostaining data, depicting similar abundance relationships of MYH3, MYH8, and MYH7 (Figure 4E). Since MYH3 and MYH8 are developmental myosins and MYH7 marks mature slow fibers, the result suggests that the COL6A6-positive population may represents a more mature fiber subset within Stage 4 muscle.

High-resolution confocal imaging further revealed that although both COL6A6 and MYH7 displayed striated patterns, their signals were spatially offset. COL6A6 localized in alternating bands between MYH7-positive regions, suggesting a distinct sarcomere-associated localization in Stage 4 MYH7-positive fibers (Figure 4F).

### Collagen VI α6 accumulates in the T-tubule compartment prior to excitation-contraction coupling proteins

T-tubules are invaginations of the sarcolemma that propagate action potentials deep into muscle fibers, enabling uniform calcium release from the sarcoplasmic reticulum (SR) via activation of the dihydropyridine receptor (DHPR) and ryanodine receptor (RyR1) (Al-Qusairi and Laporte, 2011). Previous studies have identified ECM interacting proteins within the T-tubule membranes of cardiac muscle, raising the possibility of ECM involvement in T-tubule organization and structure (Xu *et al*., 2024, Hord *et al*., 2024).

We next examined whether the intracellular striated COL6A6 pattern was associated with T-tubule development. In adult Stage 5 muscle, RyR1 displayed its expected striated distribution and COL6A6 was absent. Stage 4 fetal muscle instead contained robust striated COL6A6 and punctate RyR1, consistent with the reported immature RyR1 distribution in fetal mouse muscle (Flucher *et al*., 1999) (Figure 5A, S5A).

**Figure 5.**
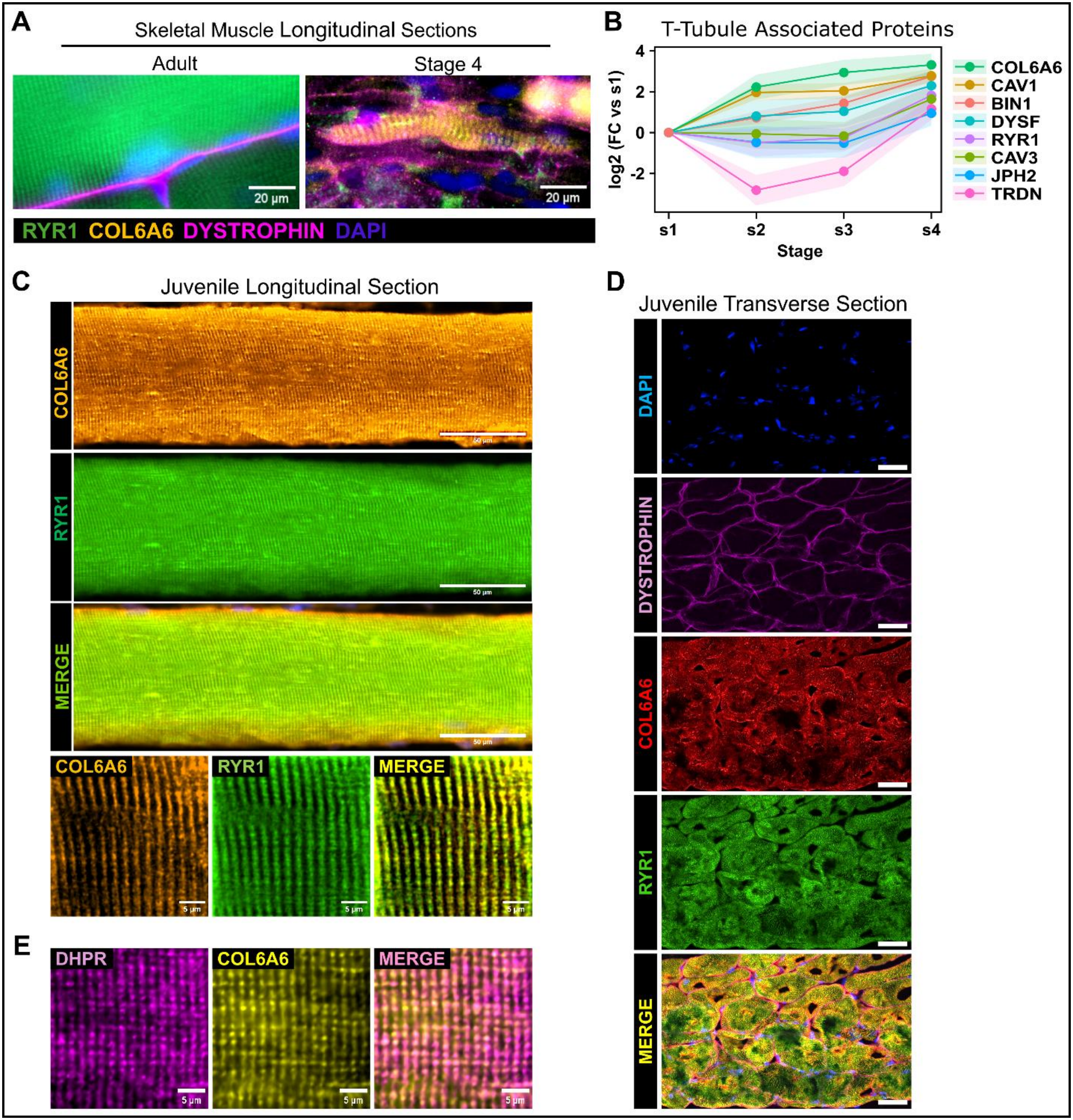
COL6A6 is a component of developing T-tubules in human skeletal muscle. (A) Immunostaining of longitudinal skeletal muscle sections reveal that in fetal Stage 4 muscle, COL6A6 (yellow) exhibits a robust striated intracellular pattern, while RyR1(green) is distributed as scattered puncta. In Stage 5 (adult) muscle, RyR1(green) displays a striated pattern, and COL6A6 is absent. Dystrophin (magenta) to outline fibers and DAPI (blue). (B) T-tubule associated proteins temporal fold change compared to Stage 1. COL6A6 upregulates from Stages 1–4. In contrast, canonical excitation–contraction (EC) coupling and T-tubule components, RyR1, CAV3, JPH2, TRDN, and SYPL2, remain low until Stage 4. CAV1 and DYSF increase in abundance early (Stages 1–2) and plateau thereafter. JPH1, an adult skeletal muscle isoform, is only detected at Stage 5, suggesting JPH2 functions prenatally. (C) Immunostaining of longitudinal juvenile skeletal muscle (ages 5 to 7) reveals COL6A6 (orange) co-localizing with RyR1 (Green) in a tight, striated intracellular pattern across fibers. COL6A6 also localizes to the basement membrane. Top, scale bar, 50 μm, Bottom, scale bar, 5 μm (D) Transverse sections confirm co-localization of COL6A6 (red) and RyR1(green) throughout the T-tubule network and around individual myofibrils. Dystrophin (magenta) DAPI (blue). scale bar, 40 μm (E) Immunostaining longitudinal juvenile skeletal muscle (ages 5-7) with DHPR (magenta) and COL6A6 (yellow). Strong colocalization supports COL6A6 as a component of the developing and Juvenile T-tubule. scale bar, 5 μm.

Given these interesting staining patterns, we next asked whether COL6A6 enrichment precedes the accumulation of canonical T-tubule and excitation–contraction coupling proteins. To determine the temporal expression pattern, we again utilized our proteomic data set. Our proteomics revealed an extensive accumulation of COL6A6 prior to broad accumulation of excitation–contraction coupling machinery and other T-tubule associated proteins. COL6A6 increased considerably from Stage 1 to Stage 4. CAV1 and DYSF, which have been implicated in membrane remodeling, T-tubule formation, and membrane repair, increased between Stages 1 and 2, plateaued at Stage 3, and rose modestly again at Stage 4. By contrast, RyR1, CAV3, JPH2, TRDN, and SYPL2 remained low until Stage 4, when their abundance only slightly increased (Figures 5B, S5B–S5J). Notably, JPH1, a major junctophilin isoform in mature skeletal muscle, was not detected until Stage 5, suggesting a developmental transition in junctophilin usage during human skeletal muscle maturation. Junctophilins function as membrane-tethering proteins at junctional membrane complexes, with JPH1 and JPH2 contributing to skeletal muscle triad organization and stabilization (Murphy *et al*., 2012, Lemerle *et al*., 2023). Together, these data demonstrates COL6A6 enrichment precedes or coincides with the initial accumulation of multiple proteins associated with T-tubule maturation and excitation–contraction coupling.

We next asked whether COL6A6 is present with other known T-tubule proteins in the more mature T-tubules that form after Stage 4 but before adulthood. For this we analyzed juvenile skeletal muscle from 5– and 7-year-old donors, rather than the adult muscle examined above. In juvenile muscle from 5– and 7-year-old donors, COL6A6 colocalized with RyR1 in organized striations across all fibers and was also present at the basement membrane in longitudinal sections (Figure 5C). Transverse sections demonstrated both COL6A6 and RyR1 localized around individual myofibrils within the apparent T-tubule network (Figure 5D). Unlike Stage 4, where striated COL6A6 was restricted to MYH7-positive fibers, juvenile muscle expressed COL6A6 across all fiber types (Figure S5K).

To further confirm COL6A6’s association with the T-tubule, we co-stained juvenile longitudinal sections with DHPR. COL6A6 and DHPR co-localized in an organized striated pattern, consistent with T-tubule localization (Figure 5E). These findings establish COL6A6 as a component of the developmental and juvenile human T-tubule network.

Four healthy adult samples were examined (ages 30, 41, 46, and 50). COL6A6 was detected in fewer than 50% of fibers in the 30-year-old sample and was undetectable in the three older samples, which indicates that COL6A6 abundance decreases with age. Further investigation will be required to determine if there is any significance of this downregulation in muscle aging.

### Collagen VI α6 demarcates myogenic domains preceding myotube formation and is present in all primary myotubes

To define the developmental context in which COL6A6 localizes during human myogenesis, we immunostained embryonic and fetal tissues spanning weeks 5–24 for COL6A6 together with markers of skeletal muscle progenitors and differentiating myofibers. Weeks 5–24, extended beyond our proteomics and the previously published scRNA-seq datasets to include more of the third wave of myogenesis which begins between 16-18 weeks. We first examined weeks 5–13, encompassing limb patterning, emergence of PAX7-positive progenitors, and primary myotube formation.

At week 5, COL6A6 formed diffuse patches throughout the limb bud before PAX7-positive cells or MYH-positive fibers were detected in the analyzed sections (Figure S6A).

By week 7, COL6A6 was organized into large domains containing clusters of PAX7-positive progenitors, many of which directly overlapped with strong COL6A6 signal. MYH remained undetectable, and H&E staining revealed predominantly undifferentiated mononuclear cells in loose connective tissue. Densely stained H&E regions corresponded spatially to COL6A6-rich domains (Figure 6A, S6A).

**Figure 6.**
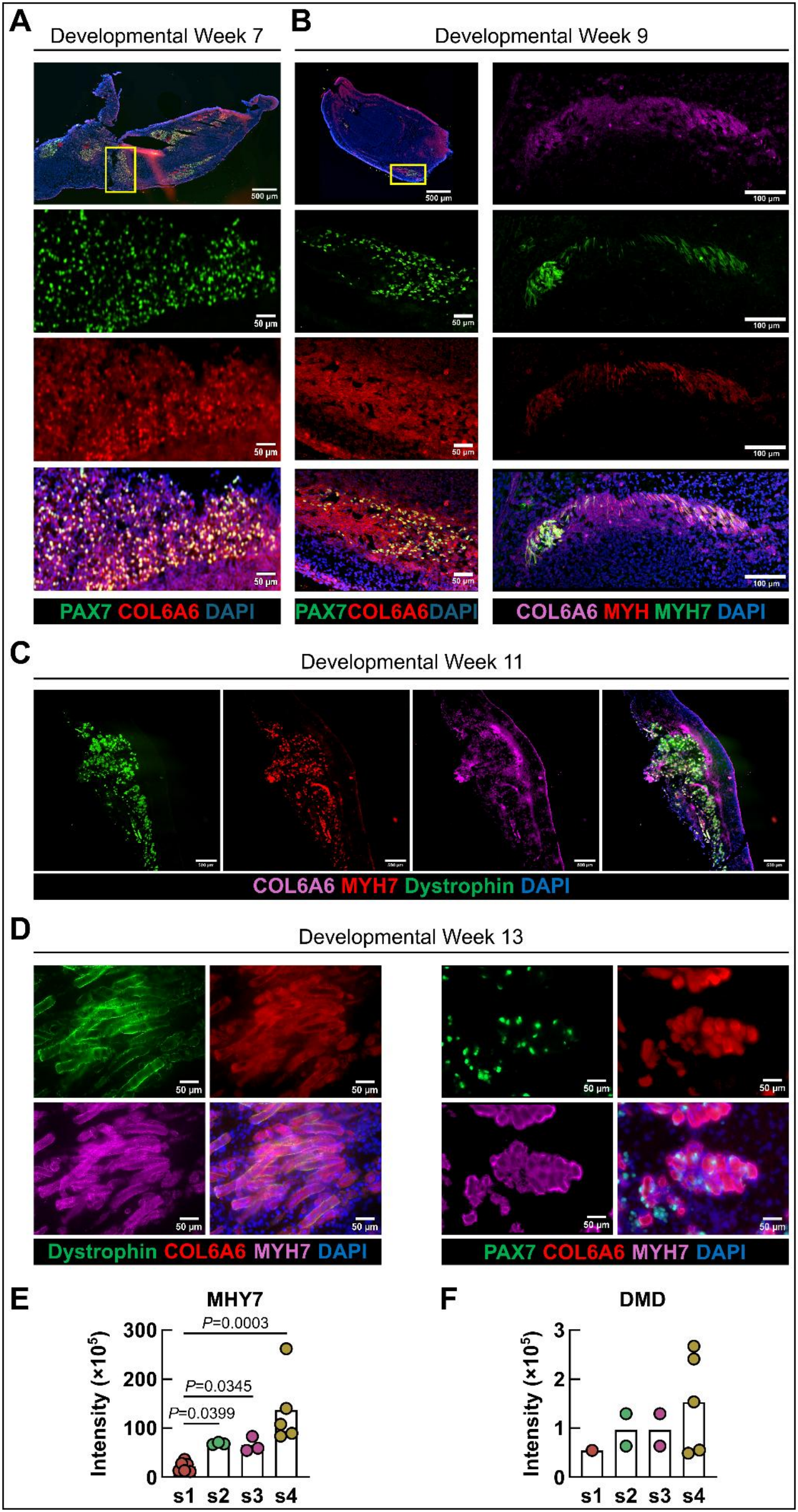
COL6A6 expression during early human developmental myogenesis. (A) Week 7 human embryonic hind limb stained with COL6A6 (red), PAX7 (green), DAPI (blue). COL6A6 localizes to regions containing clusters of PAX7⁺ SMPCs. Top, scale bar, 500 μm, Bottom, scale bar, 50 μm. (B) Left, Week 9 late embryonic/early fetal limb stained with COL6A6 (red), PAX7 (green), DAPI (blue). PAX7⁺ cells remained abundant in COL6A6 regions. Right, COL6A6 (magenta) MYH (red) MYH7 (green) Small myotubes begin to form in COL6A6 regions. Top left, scale bar, 500 μm. Bottom Left, scale bar, 50 μm. Right, scale bar, 100 μm. (C) Week 11 human fetal hindlimb muscle stained with COL6A6 (magenta) MYH7 (red) Dystrophin (green) DAPI (blue). scale bar, 500 μm. (D) Left, Week 13 human fetal hind limb muscle (longitudinal) stained for COL6A6 (red), Dystrophin (green), MYH7 (magenta) DAPI (blue). Primary myotubes expanded in size and number, forming bundles of MYH7⁺ multinucleated fibers. MYH localized to the periphery of fibers, with many fibers containing chains of 15–20 centrally aligned nuclei. Right, Week 13 Fetal limb muscle (Transverse) stained for COL6A6 (red), PAX7 (green), MYH 7 (magenta) DAPI (blue). Depicts myotube development occurring in discreet bundles. PAX7⁺ cells were detected at the periphery of and within fiber bundles. scale bars, 50 μm (E) Quantitative proteomics demonstrates MYH7 was detected at all developmental stages and increases with each stage. One-way ANOVA and Tukey’s test, *p<0.05 (F) Quantitative proteomics demonstrates Dystrophin was detected at all developmental stages.

At week 9, PAX7-positive cells remained concentrated in COL6A6-enriched regions. Small, unaligned MYH7-positive myotubes emerged within these domains and displayed intracellular COL6A6, consistent with primary myotube formation. Scattered PAX7-negative mononuclear cells outside the main domains carried low peripheral COL6A6, raising the possibility that localized deposition precedes overt myotube formation. Dense H&E regions continued to correspond to COL6A6-rich regions (Figures 6B, S6B).

By week 11, MYH7-positive, dystrophin-positive, and COL6A6-positive myotubes were larger and more dispersed than at week 9, consistent with continued fusion and growth. Extracellular COL6A6 was concentrated in fewer and larger domains with more discrete borders both within and outside regions of overt fiber formation (Figure 6C). Between weeks 11 and 13, primary myotube formation expanded substantially. Myotubes increased in both size and number and formed clusters of variable length. In the sections examined, myotubes remained MYH7-positive, with myosin heavy chain signal concentrated near the sarcolemma and limited visible sarcomere organization, consistent with an immature stage of human myotube development. Many myotubes were multinucleated and contained long, tightly aligned chains of centrally positioned nuclei, often accompanied by peripheral myosin heavy chain staining (Figures 6D). H&E and PAX7 staining further revealed skeletal muscle progenitor cells positioned along the outside of fibers, near sites of apparent fusion, and within developing myotube bundles. Consistent with this progression, regions of loose connective tissue observed at earlier time points became progressively occupied by developing myotubes (Figures 6D, S6B). MYH7 and Dystrophin was detected at all stages and we could reliably use Dystrophin to outline all myofibers by week 11 (Figure 6E-F).

### Collagen VI α6 marks later forming myogenic territories, is uniformly present in all tertiary myofibers, and persists in juvenile postnatal muscle

We next examined gestational weeks 15–24, spanning secondary myotube formation, sarcomere maturation, and late fetal myogenesis. Between weeks 15 and 18, small MYH8-positive secondary myotubes appeared around enlarged MYH7-positive primary fibers (Figure 4D-E). Primary fibers contained organized MYH and COL6A6 striations and peripheral nuclei, whereas secondary fibers displayed mixed nuclear positioning and less organized MYH, consistent with ongoing maturation.

At week 20, a population of small COL6A6-positive fibers with distinct morphology appeared near larger primary and secondary fibers. Separate regions contained strong COL6A6 localization without overt myofibers, resembling the COL6A6-rich regions observed before primary myogenesis (Figure 7B). These regions may precede or accompany new fiber formation during late fetal development.

**Figure 7.**
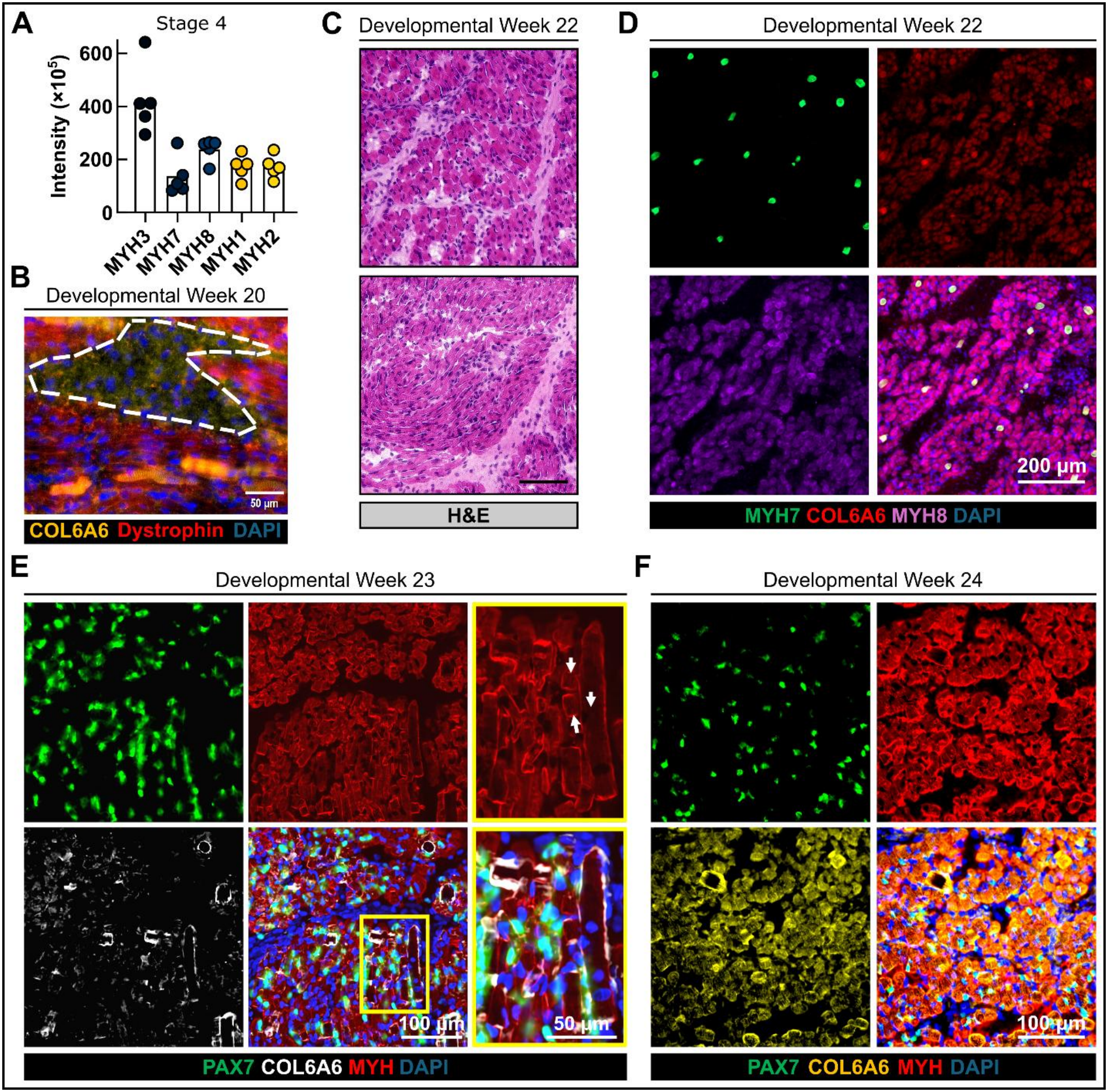
COL6A6 expression and fiber characteristics during tertiary myogenesis in human skeletal muscle. (A) Proteomic intensity of MYH isoforms during Stage 4. Canonically postnatal Myosin Isoforms MYH1 and MYH2 are present at similar levels to MYH7 and MYH8. (B) Week 20 fetal muscle, COL6A6 (yellow), Dystrophin (red), DAPI (blue). Additional regions throughout the tissue exhibited intense COL6A6 staining but lacked myofibers, reminiscent of early COL6A6-rich zones during primary myogenesis. scale bar, 50 μm. (C) H&E staining Week 22: Top, Distinct zones comprised exclusively of new small fibers with nuclei located on the periphery. Bottom, Regions containing primary, secondary, and tertiary fibers. Long striated fibers interspersed with smaller tertiary fibers with peripherally located nuclei. (D) Week 22 fetal muscle, COL6A6 (red), MYH7 (green), MYH8 (purple) DAPI (blue). Regions of COL6A6 that were devoid of myotubes are replaced by dense clusters of small myofibers. These fibers exhibited peripheral nuclei, even in mononucleated cells, and were uniformly positive for COL6A6. (E) Week 23 fetal muscle, COL6A6 (Gray), PAX7 (green), MYH (red) DAPI (blue). Tertiary myotubes became sufficiently abundant that primary and secondary fibers could no longer be reliably distinguished. Myotubes varied in size, and even small, mononucleated or binucleated fibers exhibited early sarcomeric myosin organization. PAX7⁺ cells were distributed throughout these regions, although their lineage relationship to earlier waves remains unclear. Inset depicts varying shapes of MYH positive fibers, with arrows pointing to some of the small uniquely shaped fibers. scale bar, 100 μm. Inset scale bar, 50 μm. (F) Week 24 fetal muscle, COL6A6 (Yellow), PAX7 (green), MYH (red) DAPI (blue). Tertiary fibers had hypertrophied and displayed organized, striated expression of both myosin heavy chain and intracellular COL6A6 including small binucleated fibers. At this stage, primary and secondary fibers were indistinguishable from tertiary fibers based on morphology or size. PAX7⁺ cells remained present throughout the muscle. scale bar, 100 μm.

By week 22, these COL6A6-rich regions were replaced by large bundles of small, newly forming COL6A6-positive fibers. Unlike early primary and secondary myotubes, these later-forming fibers displayed peripheral nuclear positioning, including in mononuclear cells, and were uniformly COL6A6-positive. Newly formed MYH7-positive fibers were also observed within these bundles but were substantially smaller than the earlier primary fibers (Figure 7D). H&E staining revealed distinct zones composed predominantly of these developing fibers, as well as mixed regions in which they were interspersed among larger primary and secondary fibers (Figure 7C). Their timing, morphology, and peripheral nuclear positioning were consistent with the previously described tertiary myotube population (Draeger *et al*., 1987; Ecob-Prince *et al*., 1989; Fidziańska, 1980).

At week 23, putative tertiary fibers were abundant and morphologically heterogeneous. Even mononuclear and binucleated cells displayed early MYH and COL6A6 striations. PAX7⁺ cells are distributed throughout the tertiary fibers, though it remains unclear whether they share a lineage with those of earlier myotubes or represent a distinct population influenced by the more developed tissue environment (Figure 7E).

By week 24, the later-forming fibers had expanded and all new fibers contained organized MYH and COL6A6 striations. Primary, secondary, and tertiary fibers could no longer be reliably distinguished by size, and PAX7-positive cells remained broadly distributed (Figure 7F). Connective tissue spaces present at the onset of tertiary myogenesis were largely replaced by densely packed fibers, with residual connective tissue restricted to regions resembling mature epimysium (Figure S6B).

### Collagen VI α6 maintains PAX7 expression and suppresses MYOG induction under **proliferative conditions**

We identified that COL6A6 is a prominent ECM component of human fetal skeletal muscle, and collagen VI supports PAX7+ identity in embryonic and early fetal ERBB3+NGFR+ progenitors. We next asked whether COL6A6 also regulates a more developmentally mature fetal myogenic progenitor population. We isolated CD82+NCAM+ SMPCs from week-17 human fetal lower-limb skeletal muscle (Alexander *et al*., 2016, Jensen *et al*., 2021) and examined how distinct ECM environments influenced progenitor maintenance and myogenic differentiation.

We first cultured CD82+NCAM+ SMPCs for 5 days in proliferation medium on ECM-coated substrates, including Matrigel, collagen I, collagen V, collagen VI, COL6A6, collagen I+collagen V+collagen VI+COL6A6, and collagen I+collagen V+collagen VI (Figures 8A). Across conditions, ECM coating significantly altered total cell accumulation, the proportion and absolute number of PAX7+ progenitors, and the emergence of MYOG+ differentiating cells.

**Figure 8.**
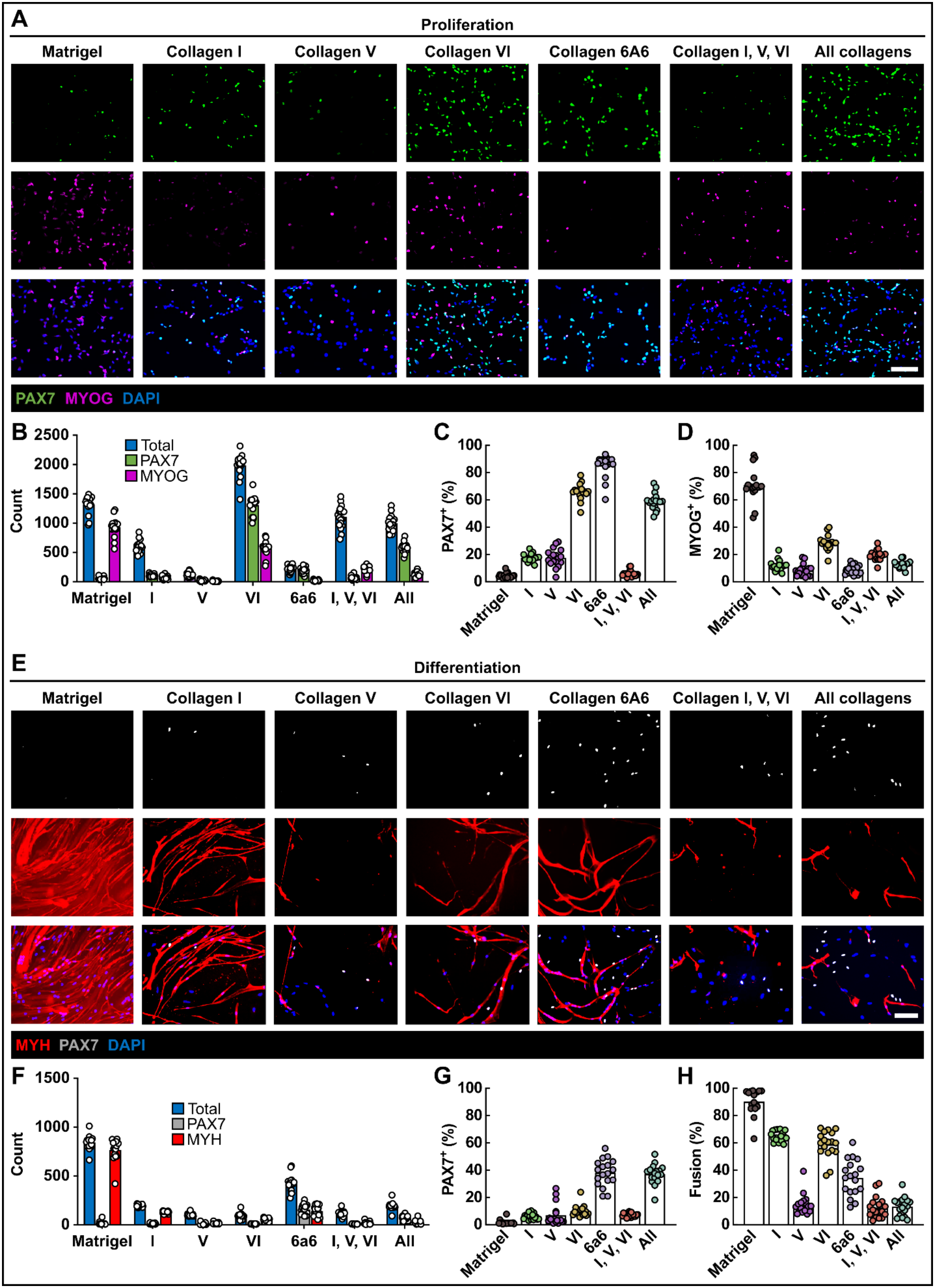
COL6A6 maintains PAX7 and suppresses MYOG in proliferative conditions and allows myotube fusion while maintaining PAX7 positive cells. (A) Representative images of SMPCs following 5 days in proliferation media cultured on various ECMs. PAX7 (green) MYOG (magenta) DAPI (blue). (B) Total number of cells (blue) total number of PAX7+ cells (green) total number of MYOG+ cells (magenta) per 1.58mm2 following 5 days in proliferation media cultured on various ECMs. (C) Percentage of PAX7+ nuclei following 5 days in proliferation media cultured on various ECMs per 1.58mm2. (D) Percentage of MYOG+ nuclei following 5 days in proliferation media cultured on various ECMs per 1.58mm2. (E) Representative images of SMPCs and myotubes following 5 days in differentiation media cultured on various ECMs. PAX7 (gray) MYH (red) DAPI (blue). (F) Total number of cells (blue) total number of PAX7+ cells (grey) total number of fused cells (red) per 1.58mm2 following 5 days in differentiation media cultured on various ECMs. (G) Percentage of PAX7+ nuclei following 5 days in differentiation media cultured on various ECMs per 1.58mm2. (H) Percentage of fused nuclei following 5 days in differentiation media cultured on various ECMs per 1.58mm2.

Evaluating both percentages and absolute counts revealed large substrate-dependent differences in cell accumulation, which could reflect differences in initial adhesion, survival, or proliferative expansion. For example, SMPCs cultured on collagen I expanded to nearly ten times the number of cells found on collagen V (Figure 8B), yet the percentages of PAX7⁺ and MYH⁺ cells were similar on the two substrates (Figures 8C-D).

COL6A6 had the highest proportion of PAX7+ cells and the lowest proportion of MYOG+ cells. Matrigel had the lowest proportion of PAX7+ cells and highest proportion of MYOG+ cells. Collagen VI had the second highest proportion of PAX7+ cells but also the highest proportion of MYOG+ cells. Interestingly, the combination of collagen I, collagen V, and collagen VI resulted in having one of the lowest proportions of PAX7+ cells and third highest proportion of MYOG+ cells. Combining COL6A6 with collagen I, collagen V, and collagen VI increased the proportion of PAX7+ cells to the third highest of all groups, and significantly lowered the proportion of MYOG+ cells. Together, these findings identify COL6A6 as a matrix cue that actively preserves fetal SMPC identity, maintaining PAX7 expression and suppressing MYOG induction even under proliferative conditions.

ECM proteins can also act through soluble or partially soluble cues. We next cultured CD82+NCAM+ SMPCs on gelatin-coated substrates in proliferation medium supplemented with the same ECM conditions. Soluble ECM supplementation again produced significant differences across conditions in total cell number, PAX7+ progenitor maintenance, and MYOG+ differentiation.

Among the soluble ECM conditions, COL6A6 maintained the largest PAX7+ progenitor population. Soluble COL6A6 produced the lowest level of MYOG+ differentiation while maintaining the highest proportion and absolute number of PAX7+ cells, with an intermediate total cell number. COL6A6 supplemented in the media lead to significantly more cell accumulation then when coated on the culture substrate (Figure S7).

The combination of collagen I, collagen V, and collagen VI resulted in having one of the lowest proportions of PAX7+ cells. Combining COL6A6 with collagen I, collagen V, and collagen VI significantly increased the proportion of PAX7+ cells, to the second highest proportion of all groups and behind COL6A6 alone (Figure S7). These data indicate that COL6A6 preserves the PAX7+ progenitor state and restrains differentiation of human fetal CD82+NCAM+ SMPCs under proliferative culture conditions as both a culture substrate and when supplemented in media.

### Collagen VI α6 supports differentiation without depleting PAX7-positive progenitors

We next asked whether the same ECM environments altered terminal myogenic differentiation and fusion after mitogen withdrawal. CD82+NCAM+ fetal SMPCs were cultured for 5 days in low-mitogen N2 differentiation medium on ECM-coated substrates similar to the proliferation experiments. We quantified myotube formation, fusion, total cell retention, and residual PAX7+ progenitors (Figures 8E-8H). Under these conditions, ECM substrates significantly influenced myotube architecture and fusion efficiency as well as PAX7 retention.

Matrigel had the highest amounts of fusion, both proportional and absolute number. However, it also had the lowest proportion and total number of residual PAX7+ cells following fusion. Interestingly, where COL6A6 restrained MYOG in proliferation medium, substrate-coated COL6A6 supported multinucleated myotube formation in N2 medium. COL6A6 produced the second highest total number of fused nuclei and the fourth highest proportion of fused nuclei. However, COL6A6 also maintained the highest number and proportion of PAX7+ cells. Again, the combination of collagen I, collagen V, and collagen VI resulted in having one of the lowest proportions and total accumulation of PAX7+ cells. Combining COL6A6 with collagen I, collagen V, and collagen VI significantly increased the proportion of PAX7+ cells, to the level reached by COL6A6 alone. This combination produced the second highest total number of PAX7+ cells, behind COL6A6 alone. These findings identify COL6A6 as a matrix cue that lets differentiation proceed without exhausting the progenitor pool, the balance required for fetal muscle to build new fibers while retaining cells that can later become satellite cells.

Finally, we examined whether ECM supplementation in the media produced similar effects during N2-induced differentiation on gelatin-coated substrates (Figure S7). Soluble ECM again resulted in distinct outcomes from substrate-coated ECM. The proportion of fused cells decreased in all groups compared to substrate coated ECM, except for collagen V and the collagen I, collagen V, and collagen VI combined group where fusion percentages increased. The collagen VI and COL6A6 groups resulted in no fusion at all. However, again COL6A6 had the highest total number and highest percentage of residual PAX7+ cells. Interestingly the combination of collagen I, collagen V, and collagen VI resulted in some of the lowest numbers and proportions of PAX7+ cells. Combining COL6A6 with collagen I, collagen V, and collagen VI again significantly increased the proportion of PAX7+ cells, to the level reached by COL6A6 alone (Figure S7). This combination also produced the second highest total number of PAX7+ cells, behind COL6A6 alone.

Together, all these culture experiments indicate that fetal SMPC fate depends on both ECM composition and mode of presentation. Collagen I and Collagen VI broadly supported cellular accumulation, Collagen V restricted expansion and differentiation, and COL6A6 preserved PAX7+ progenitor identity in proliferation medium while allowing myotube formation and retention of a residual progenitor pool during differentiation. These *in vitro* patterns resemble the spatial relationships observed in developing human muscle. PAX7+ progenitors differentiating into the secondary MYH8 fibers were associated with primary fibers containing COL6A6 in the basal lamina, whereas large pools of undifferentiated PAX7+ progenitors were observed in COL6A6-rich environments. In every condition and every experiment, cultures containing COL6A6 resulted in the highest levels of PAX7+ retention.

## Discussion

This study establishes a proteomic, structural, and functional framework for human skeletal muscle development from embryonic through late fetal stages and adult. The stage-resolved proteome and matrisome, provided in full as Tables S1 to S3, are a quantitative reference for the composition of the developing human muscle matrix and a resource for the design and evaluation of engineered human muscle models. Together with our earlier transcriptomic study of the same developmental series (Xi *et al*., 2020), this represents the most comprehensive investigation of human embryonic and fetal skeletal muscle development since the foundational morphological studies of the late 1980s. By integrating quantitative proteomics, high-resolution tissue imaging, human ECM-derived myoscaffolds, and defined culture assays, we demonstrate that the extracellular matrix is extensively remodeled during human myogenesis and can directly influence skeletal muscle progenitor cell fate. Within this developmental landscape, we identify COL6A6 as a temporally and spatially regulated developmental niche component that links PAX7-positive progenitor cell maintenance with myofiber formation and maturation.

Our findings provide morphological and molecular support for three waves of human myogenesis comprising primary, secondary, and tertiary myofiber formation. This trajectory differs from the two-waves of myogenesis described in mouse muscle development. These observations demonstrate that there are features specific to human development that are not recapitulated in commonly used animal models.

COL6A6 was associated with each major stage of human myofiber formation. It was present in primary myotubes and their basal lamina, adjacent to emerging secondary fibers, and consistently expressed in tertiary myotubes and juvenile postnatal fibers. Secondary myotubes form alongside primary fibers, and COL6A6 deposited by primary fibers may help establish a local environment that supports the recruitment, alignment, or differentiation of secondary progenitors. Its presence in all examined tertiary myotubes and juvenile fibers further supports the morphological model proposed by Draeger and confirmed by colleagues (Draeger et al., 1987; Ecob-Prince et al., 1989), in which tertiary myotubes contribute substantially to the postnatal human myofiber population. COL6A6 may provide a molecular link between fetal tertiary myotubes and juvenile muscle.

The developmental proteome revealed extensive remodeling of the muscle ECM. Fetal and adult human ECM-derived myoscaffolds exerted different effects on Stage 4 SMPCs, demonstrating that developmental ECMs are functionally distinct rather than interchangeable structural substrates. COL6A6 increased from embryonic into fetal development, reached its highest abundance during Stage 4 myogenesis, and declined substantially in adult muscle. This temporal pattern distinguishes it from ECM proteins broadly retained or accumulated throughout development and through adulthood and suggests a specialized role during developmental progenitor expansion and myofiber maturation.

COL6A6 also occupied both extracellular and intracellular developmental compartments. In addition to its basal lamina localization, it formed intracellular striated patterns associated with the developing sarcomere and T-tubule. Its persistence within the T-tubule network of juvenile postnatal fibers identifies COL6A6 as a component of the developing human myofiber T-tubule system. This places its function beyond tissue architecture and the progenitor niche alone. COL6A6 may contribute both to progenitor regulation and to the structural organization, stability, and signaling of maturing myofibers.

The T-tubule system is essential for skeletal muscle function and conducts action potentials from the sarcolemma into the interior of the muscle fiber, enabling coordinated excitation–contraction coupling and muscle contraction. Although the T-tubule lumen is continuous with the extracellular space and contains extracellular fluid, the molecular composition of the luminal matrix remains incompletely characterized. Given the deformation experienced by muscle fibers during contraction, COL6A6 may function as a structural component that contributes to T-tubule stability.

Several membrane proteins that mediate interactions between the extracellular matrix and the sarcolemma are also present in the T-tubule membrane, raising the possibility that similar extracellular matrix interactions occur within the T-tubule system. collagen VI is structurally distinct from fibrillar collagens, assembling into flexible beaded microfilaments rather than rigid fibrils (Cescon *et al*., 2015). This architecture may be particularly well suited to the T-tubule environment, where structural support must be maintained while accommodating repeated membrane deformation during muscle contraction (Hord *et al*., 2024, Xu et al, 2024,). In addition, the porous and flexible organization of collagen VI microfilaments may permit the movement of ions and soluble proteins through the T-tubule lumen while preserving local structural integrity. Additionally, T-tubules develop through the invagination of the sarcolemma membrane. The beaded filament structure may also provide a substrate that is flexible enough to maintain interactions with the sarcolemma, stabilizing it as it invaginates to form T-tubules (Lemerle *et al*., 2023). Together, these properties support the hypothesis that COL6A6 contributes to the mechanical stabilization and functional organization of the T-tubule system.

Our functional assays demonstrate that COL6A6 regulates the balance between progenitor maintenance and differentiation. Under proliferation conditions, both substrate coated and soluble COL6A6 maintained a vast majority of cells as PAX7+ and limited the expression of MYOG, maintaining the SMPCs in more progenitor like state. The maintenance of the progenitor like state was observed with both early ERBB3-positive/NGFR-positive progenitors and more developmentally mature fetal CD82-positive/NCAM-positive SMPCs demonstrating that COL6A6 acts across multiple stages of myogenic development. collagen VI is not uniformly supportive of myogenesis. In Duchenne muscular dystrophy, oculopharyngeal muscular dystrophy, and inclusion body myositis, collagen VI increases in abundance in fibrotic muscle and is produced principally by fibro-adipogenic progenitors, and introduction of patient-derived FAPs into regenerating muscle impairs myogenic fusion and depletes PAX7-positive muscle stem cells (Muraine *et al*., 2026). The progenitor-supporting activity we observe is therefore specific to the developmental context and to the α6 chain. Its activity also differed from that of α1-, α2-, and α3-containing collagen VI, which supported greater cellular accumulation but retained fewer PAX7-positive cells. Interestingly, when COL6A6 was mixed with other Collagens, the PAX7 positive population was maintained more than Collagen mixtures without COL6A6.

COL6A6 did not permanently inhibit differentiation and myogenesis. When SMPCs were cultured in media that promotes differentiation, it supported myotube formation while preserving a substantial PAX7-positive population. Matrigel and collagen I promoted fusion but left fewer residual PAX7-positive cells. This demonstrates that COL6A6 behaves as a context-dependent niche component that maintains the progenitor pool and restrains differentiation in proliferative conditions but permits differentiation in pro-myogenic conditions, without depleting the progenitor pool. This behavior reflects the competing requirements of fetal muscle, which must rapidly generate and enlarge myofibers without exhausting its progenitor population.

The spatial presentation of COL6A6 may contribute to this context dependence. During early myogenesis, early PAX7-positive cells were embedded within COL6A6-enrich regions. At later stages, PAX7-positive cells were more closely associated with differentiating fibers containing COL6A6 in their basal lamina. Studies in satellite cells have shown that cell polarization dictates whether satellite cells symmetrically or asymmetrically divide (Dumont *et al*., 2015, Feige *et al*., 2018). Diffuse and bound COL6A6 may provide distinct regulatory signals and play a role in cell polarization. Diffuse presentation around the cell may induce symmetric division and progenitor expansion. Planar presentation on one side of the cell, along a myofiber, could instead provide polarity cues that promote asymmetric division, generating differentiating cells while retaining a progenitor population. This needs to be further investigated, however, this explanation provides a link between what we observed experimentally and what we observed during *in vivo* human development.

The developmental localization of COL6A6 was highly dynamic. During gestational weeks 13–15, when secondary MYH8-positive fibers begin to emerge, COL6A6 was present in the basal lamina of primary fibers. Between weeks 15 and 18, its localization in many primary fibers shifted from the basal lamina to the internal striations of the developing T-tubule. This coincided with an expansion of MYH8-positive fibers and enlargement of all myofibers. From approximately weeks 19–20 onward, when tertiary fibers begin to appear, COL6A6 was detected in both the T-tubule and basal lamina of primary and tertiary fibers. These temporal associations are consistent with a model in which basal-lamina-associated COL6A6 contributes to progenitor maintenance and polarity, where its transient reduction from the basal lamina permits increased differentiation and secondary fiber growth.

An additional note, the distinct abundance, localization, and functional activity of COL6A6 compared to α1-, α2-, and α3-containing collagen VI, further raise the possibility that it participates in noncanonical molecular assemblies. One possibility is that the COL6A6 chain forms a rare homotrimer, in contrast to the heterotrimer organization of most collagens (Shoulders & Raines, 2009, Chang *et al*., 2012, Sharma et al, 2017). However, direct biochemical and structural investigation is required to establish the composition of COL6A6-containing complexes.

A key aspect of our study was the confirmation and developmental contextualization of tertiary myofiber formation. Tertiary fibers emerged rapidly and became abundant, with numerous PAX7-positive cells distributed throughout the surrounding tissue. These fibers displayed distinct morphology, substantial size heterogeneity, and both intracellular and basal-lamina COL6A6 localization. Their abrupt expansion and distinct morphological and molecular features raise the possibility that tertiary fibers arise from a progenitor source or activation state that differs from those contributing to primary and secondary myogenesis. This interpretation is consistent with studies identifying multiple myogenic and PAX7-positive cell populations in postnatal human skeletal muscle, each with distinct behavioral and functional properties (Motohashi & Asakura, 2014, Hwang *et al*., 2013).

In this study we observed that all tertiary myotubes and all postnatal juvenile fibers were COL6A6-positive, supporting Draeger’s observation that tertiary fibers generate the majority of mature human muscle fibers. Mouse models assume that mature fibers arise predominantly from secondary myotubes, whereas the human trajectory appears to proceed through tertiary fibers. This difference in fiber origin may explain why many successful preclinical trials fail to translate into effective human therapies. If COL6A6 tertiary fibers form postnatal human muscle, and support a unique satellite cell niche, then their absence in adult ECM may create a regenerative block that mouse models do not recapitulate. Our findings offer a molecular and structural framework for understanding human skeletal muscle development and establish the basis for several avenues of future investigation. One application is in the context of human pluripotent stem cell-derived skeletal muscle models, which are increasingly used in disease modeling, drug screening, and regenerative medicine. However, many of these models fail to fully replicate the structural and functional maturation observed *in vivo*. Developed T-tubule organization and COL6A6 expression may be new developmental benchmarks of maturity to include when studying *in vitro* models of human myogenesis.

Lastly, the insights provided here emphasize the need to re-evaluate human-specific developmental features when translating biology from animal models. In the case of skeletal muscle, the human reliance on tertiary myotubes and their distinct ECM environment may help explain why promising regenerative therapies developed in rodents often fail in clinical trials. Reconstructing human-specific pathways and mechanisms *in vitro* and in engineered scaffolds could bridge this translational gap and inform new strategies for muscle repair and regeneration.

Mutations in COL6A1, COL6A2, and COL6A3 cause Ullrich congenital muscular dystrophy, Bethlem myopathy, and myosclerosis myopathy (Merlini *et al*., 2008; Gualandi *et al*., 2009; Briñas *et al*., 2010). No human disease has yet been attributed to COL6A6, and the expected phenotype of loss of function may be the reason. If COL6A6 contributes to progenitor maintenance and T-tubule maturation during the third wave of human myogenesis, biallelic loss of function would present prenatally or in the neonatal period rather than as a progressive childhood dystrophy. The predicted presentation includes reduced fetal movement, arthrogryposis, congenital hypotonia, or respiratory failure at birth. One homozygous nonsense variant, p.Arg2198Ter, has been reported as an ambiguous candidate finding in a large consanguineous clinical exome cohort (Monies *et al*., 2019). This variant truncates only the final 65 residues of the 2263-residue chain and was ascribed to a non-neuromuscular presentation, which leaves the prediction above untested. Identifying such a patient will require searching prenatal and neonatal cohorts rather than childhood dystrophy registries, and is a focus of future work.

## Materials and Methods

### Resource Availability

#### Lead contact

Further information and requests for resources and reagents should be directed to and will be fulfilled by the lead contact, Rachelle H. Crosbie.

## Materials availability

This study did not generate new unique reagents.

## Data and code availability

Processed quantification is provided as Tables S1 and S2, comprising normalized LFQ intensities for all identified proteins by stage (Table S1), the full matrisome quantification by stage (Table S2). Previously published human skeletal muscle scRNA-seq data reanalyzed here are available from our previous study (Xi *et al*., 2020) under GEO accession GSE147457.

Microscopy data are available from the lead contact on request. All original code and data has been deposited at https://github.com/dphelzer/Gibbs_COL6A6 and archived at Zenodo and is publicly available as of the date of publication. Any additional information required to reanalyze the data reported in this paper is available from the lead contact upon request.

## Experimental Model and Subject Details

### Human tissue specimens

Human fetal skeletal muscle (developmental weeks 5–24) and postnatal (juvenile and adult) skeletal muscle. HFT was acquired from UCLA hospital and commercial sources using IRB #20-000197. Use of human tissues and HFT was deemed IRB exempt by the UCLA Office of the Human Research Protection Program.. Postnatal tissue (ages 5 to 67) was obtained from NDRI autopsy and elective surgeries performed at UCLA. Tissue was collected under IRB #20-000197 (fetal/human, exempt). Informed consent and de-identification were obtained in accordance with institutional guidelines. Developmental staging followed the five transcriptional stages we defined previously (Xi *et al*., 2020) and shown in Figure 1A. Stage 1 spans (weeks 5–7.5), Stage 2 (weeks 7.5–9), Stage 3 (weeks 9–15), Stage 4 (weeks 16–19), and Stage 5 (postnatal). Proteomic cohort used n = 6, 3, 3, 5, 7 for Stages 1–5 respectively. Immunofluorescence and histology used N=3 per stage or gestational week.

### Skeletal muscle progenitor cell (SMPC) isolation

Skeletal muscles from whole limbs were separated from bones and skin. Muscles were washed in wash buffer (DMEM/F12, 10% fetal bovine serum, 1% penicillin-streptomycin, 0.1% amphotericin). Washed tissue was then mechanically chopped into small pieces at RT in digestion buffer made of wash buffer supplemented with 2 mg/ml of Collagenase II, 1 mg/ml of Dispase II and 50 μg/ml of DNase I. Chopped tissues were further incubated in digestion buffer on a shaker at 37°C for 20 minutes with intermittent trituration. Fluorescence-activated cell sorting (FACS) buffer consisting of PBS supplemented with 1% FBS and 1% P/S was added to stop digestion. Digested tissues were filtered through 100 μm cell strainers and spun down. Cell pellets were resuspended in FACS buffer, filtered through 70 μm cell strainers, spun down and resuspended again in small volumes of FACS buffer. Cells were then incubated on ice with antibodies against CD31, CD45, CD235a and either NCAM and CD82 or ERBB3 and NGFR. Stained cells were sorted on BD FACS Aria sorters. SMPCs were sorted on CD31-, CD45-, CD235a-, NCAM+, CD82+ or CD31-, CD45-, CD235a–, ERBB3+, NGFR+.

### Generation of decellularized myoscaffolds

Myoscaffolds were generated by on-slide decellularization, adapted from the mouse protocol we established previously (Stearns-Reider *et al*., 2023). Transverse cryosections 50 μm thick were placed into liquid-nitrogen-cooled 48-well plates and dried for 2 h at room temperature, and decellularized in 1% SDS under constant rotation (50 rpm) for stage-specific durations: 30 min for adult Stage 5 tissue and 3 min for Stage 4 tissue, determined by SDS time-course optimization (Figure 1B). Scaffolds were then rinsed in 1× PBS, deionized H₂O, and a final 1× PBS wash (30 min each under rotation) and used the same day. Decellularization was confirmed by H&E and laminin immunofluorescence.

### SMPC seeding on scaffolds and purified matrices

10,000 SMPCs per well were seeded onto hESC-qualified Matrigel (Corning, 354277) stage-specific myoscaffolds, or purified matrices comprising collagen I, collagen V, collagen VI, COL6A6, and defined combinations at a concentration of 10ug/mL. Cells were maintained in differentiation medium for 5 days, then fixed and stained. For the purified ECM experiments (Figure 8), conditions were tested across proliferation and differentiation media on ECM (10ug/mL) or 0.1% gelatin coated substrates (5 days in proliferation media or 5 days in differentiation media. For 0.1% gelatin coated experiments, proliferation media and differentiation media were supplemented with listed ECMs at a concentration of 10ug/mL.

### Quantitative mass spectrometry

Proteomic analysis was performed in the Hansen laboratory.

### Tissue processing and three-fraction extraction

Frozen skeletal muscle samples were cryopulverized in liquid nitrogen. Equal amounts of wet tissue were processed from each sample using a three-fraction extraction workflow that separates cellular proteins, soluble extracellular matrix (sECM), and insoluble extracellular matrix. Extractions were performed at a ratio of 200 μL extraction buffer per mg of tissue.

### Protein digestion and peptide preparation

Samples were homogenized in high-salt buffer with protease inhibitor, subjected to sequential high-salt and 6 M guanidine extraction, and the remaining insoluble ECM fraction was digested with hydroxylamine buffer.

Proteins from the guanidine-soluble fraction were reduced with dithiothreitol and alkylated with iodoacetamide prior to enzymatic digestion. Samples were digested with sequencing-grade modified trypsin using a filter-aided sample preparation (FASP) workflow to ensure efficient proteolysis and removal of chaotropes and detergents. Digestion was carried out overnight at 37°C. Peptides were recovered from the filters, desalted using C18 solid-phase extraction, and dried by vacuum centrifugation prior to LC–MS/MS.

### Liquid chromatography–tandem mass spectrometry

Peptides were analyzed on an EvoSep One liquid chromatography system coupled to a Bruker timsTOF mass spectrometer using a 45-min gradient. Data were acquired in data-dependent acquisition mode with parallel accumulation–serial fragmentation (DDA-PASEF), enabling high sequencing depth and reproducible MS1 intensity measurements across all samples.

### Database searching and protein identification

Raw data files were searched using MSFragger against the UniProt human proteome database including isoforms. Searches were performed in closed mode with carbamidomethylation of cysteine specified as a fixed modification, and protein N-terminal acetylation, pyroglutamate formation from N-terminal glutamine, oxidation of methionine and proline, and deamidation of asparagine and glutamine specified as variable modifications.

Peptide and protein identifications were filtered to standard false discovery rate thresholds prior to quantification.

### Label-free quantification and normalization

Protein abundances were determined using label-free quantification with match-between-runs (LFQ-MBR) enabled. Equal amounts of starting tissue were processed and analyzed for each sample, and protein intensities reflect relative protein abundance per unit tissue. Quantitative values are reported as normalized LFQ intensities in arbitrary units.

### Immunofluorescence and histology

Skeletal muscle cryosections 10 μm thick were briefly rinsed in phosphate-buffered saline containing 0.1% Tween-20 (PBS-T, 50 mL PBS supplemented with 50 μL Tween-20 stock solution), followed by two washes of 5–10 min each to remove residual optimal cutting temperature (OCT) compound. Tissue sections were then fixed in 4% paraformaldehyde (PFA) for 10 minutes at room temperature and then washed in PBS-T with one brief rinse followed by three washes of 5–10 mins.

Tissues were then permeabilized using 0.3% Triton X-100 in PBS for 10 min at room temperature. Tissues were then briefly rinsed with PBS-T followed by three 5-10 min washes.

Tissues were then blocked at room temperature for 1 hour. (Blocking buffer = 0.05% gelatin, 3% bovine serum albumin (BSA), and 10% goat serum).

Following blocking, sections were incubated overnight at 4°C with primary antibodies (see Key Resources Table) at a concentration of 2.5-10ug/ml in PBS containing 1% goat serum.

Following incubation, sections were briefly rinsed with PBS-T followed by three 5–10 min washes. Sections were then incubated with species-appropriate, fluorophore-conjugated secondary antibodies (see Key Resources Table) diluted 1:500 in PBS for 1 h at room temperature in the dark. Sections then underwent three 5-10 min washes with PBS. Following the final wash, sections were briefly rinsed in distilled water and air-dried for 5–10 min in the dark.

Sections were then mounted using VECTASHIELD Antifade Mounting Medium with DAPI (Vector Laboratories), coverslip applied and sealed using clear nail polish. Slides were then immediately imaged or stored at 4°C.

H&E staining followed standard protocols.

### Microscopy

Samples were imaged using the Nikon AX R with NSPARC, Zeiss LSM 880 Confocal with 2-photon, or Keyence BZ-X800.

### Image Quantification

Fusion index was calculated as the percentage of nuclei within MYH⁺ cells containing ≥3 nuclei, relative to total nuclei. PAX7⁺ nuclei were counted and quantified as a percentage of total nuclei. MYOG+ nuclei were counted and quantified as a percentage of total nuclei.

Quantification was performed in Fiji/ImageJ (Schindelin *et al*., 2012). N=3, Six 1.58mm fields of view quantified per N.

## Statistical analysis

### PAX7/Fusion (Figure 1)

PAX7 retention and fusion index were compared between conditions by permutation test, with step-down maximum T adjustment of P-values.

### PAX7/MYOG/Fusion/Totals (Figure 8)

For cells on proliferation media, the number of total nuclei were compared between conditions by negative binomial regression and the number of PAX7+ and MYOG+ nuclei were compared between conditions using binomial regression. For cells in differentiation media the number of total nuclei were compared between conditions by negative binomial regression and the number of PAX7+ cells and number of fused cells were compared between conditions using binomial regression. Cluster-robust standard errors with the CR2 small sample bias correction was used to adjust t-statistics. P-values were adjusted across all contrasts (coatings) and measurements (totals, PAX7/MYOG counts, fusion) within experiment (proliferation or differentiation) using the Benjamini-Hochberg procedure.

### Proteomics

PCA, PLS-DA, VIP, and heatmap analyses were performed in MetaboAnalyst 3.0.

Protein intensity values were log2 transformed and proteins were kept only if they were detected in ≥3 samples in at least one developmental stage. Given the substantial missing not at random pattern containing crucial biological insight, we did not remove proteins based on overall detection and instead statistically compared detection and missingness without spurious imputation using proDA. Monotonic changes across the four stages were assessed by encoding the stages as numeric covariates, generating a single regression coefficient aliased as “slope.” Pairwise contrasts were conducted encoding stages as factors. Dimensionality reduction was conducted using distance calculations in proDA followed by multidimensional scaling.

## Acknowledgments

We thank Gina Ravenscroft, Ichizo Nishino, Wakako Yoshioka, Carsten G. Bönnemann, Francesco Muntoni, Monkol Lek, Judith Melki, Reghan Foley, Frances Evesson, and Ikeoluwa Osei-Owusu for productive discussions regarding COL6A6 variants and neuromuscular phenotypes. We thank the Flow Cytometry and Microscopy Cores from the Eli and Edythe Broad Center of Regenerative Medicine and Stem Cell Research (BSCRC) at the University of California, Los Angeles (UCLA). We thank Maria Izabel Cavassim Alves and the UCLA QCBio Collaboratory for your consultations. HFT was in part funded by NIH R01AR064327 and unrestricted funds. No NIH funds were used to obtain HFT after September 2025. D.E.G was supported by a Howard Hughes Medical Institute (HHMI) Gilliam Fellowship, UCLA MIMG Warsaw Fellowship, and UCLA NIH T32 Muscle Cell Biology Training Program. This work is funded in part by A.D.P. from a CIRM Quest award (#DISC2-08824), an NIAMS/NIH grant (R01AR064327), the BSCRC/Ablon Scholar Award, the George and Nouhad Ayoub Chair for Life Science Innovation, and the Alfred E. Mann Family Foundation Award. No NIH funds were used to obtain HFT after September 2025.

## Author Contributions

Conceptualization, D.E.G., R.H.C., and A.D.P.; Methodology, D.E.G., D.H., M.C.M., A.D.P., and R.H.C.; Investigation, D.E.G., K.M., D.H., V.G.-G., M.T., M.H.A., M.C.M.; Formal Analysis, D.E.G., D.H., M.H.A., M.C.M., and K.C.H.; Resources, J.F., V.A., K.M.S.-R., R.T., K.C.H., A.D.P., and R.H.C.; Writing – Original Draft, D.E.G. and R.H.C.; Writing – Review and Editing, all authors; Visualization, D.E.G.; Supervision, A.D.P. and R.H.C.; Funding Acquisition, R.H.C. and A.D.P.

## Declaration of Interests

R.H.C. is a co-founder of Pagoda Bio, with equity and a position on the scientific advisory board of the company, which is developing small-molecule sarcospan enhancers.

A.D.P. is co-founder of MyoGene Bio and on SAB. The remaining authors declare no competing interests.

Key Resources Table.

| **REAGENT or RESOURCE** |  |  |
|---|---|---|
| **Antibodies** |  |  |
| Rabbit polyclonal anti-COL6A1 | Thermo Fisher Scientific (Invitrogen) | Cat# PA5-82668; RRID: AB_2789824 |
| Rabbit polyclonal anti-COL6A6 (aa 430–982) | antibodies-online | Cat# ABIN7148261; |
| Rabbit polyclonal anti-Collagen VI (α1–3) | Fitzgerald Industries International | Cat# 70R-CR009x; RRID: AB_1283876 |
| Rabbit recombinant monoclonal anti-Collagen VI (clone ARC1725 / 7J1P4) | Thermo Fisher Scientific (Invitrogen) | Cat# MA5-38207; RRID: AB_2898124 |
| Mouse monoclonal anti-DHPR α-subunit (clone IIID5E1) | DSHB | Cat# IIID5E1; RRID: AB_528198 |
| Mouse monoclonal Anti-Human Dystrophin (Mandys107) | DSHB | Cat# MANDYS107(4H8) RRID: AB_2618158 |
| Rabbit polyclonal anti-Laminin | Sigma-Aldrich | Cat# L9393; RRID: AB_477163 |
| Mouse monoclonal anti-MYH1 (MyHC Type IIX; clone 6H1) | DSHB | Cat# 6H1; RRID: AB_2314830 |
| Mouse monoclonal anti-MYH2 (MyHC Type IIA; clone 2F7) | DSHB | Cat# 2F7; RRID: AB_1157865 |
| Mouse monoclonal anti-MYH3 (embryonic MyHC; clone BF-45) | DSHB | Cat# BF-45; RRID: AB_10573810 |
| Mouse monoclonal anti-MYH4 (MyHC Type IIB; clone 10F5) | DSHB | Cat# 10F5; RRID: AB_1157896 |
| Mouse monoclonal anti-MYH7 (slow MyHC; clone A4.951) | DSHB | Cat# A4.951; RRID: AB_528385 |
| Mouse monoclonal anti-MYH8 (neonatal/fast MyHC; clone N3.36) | DSHB | Cat# N3.36; RRID: AB_528380 |
| Mouse monoclonal anti-Myosin Heavy Chain, sarcomere (pan-MyHC; clone MF 20) | DSHB | Cat# MF 20; RRID: AB_2147781 |
| Mouse monoclonal anti-PAX7 | DSHB | Cat# PAX7; RRID: AB_528428 |
| Mouse monoclonal anti-RyR1/RyR2 (clone 34C) | DSHB | Cat# 34C; RRID: AB_528457 |
| Anti-human CD31, FITC-conjugated | Thermo Fisher Scientific | Cat# 11-0319-42; RRID: AB_2043835 |
| Anti-human CD31, PE-conjugated | Thermo Fisher Scientific | Cat# 12-0319-42; RRID: AB_10669160 |
| Anti-human CD31, APC/Cy7-conjugated | BioLegend | Cat# 303120; RRID: AB_10640734 |
| Anti-human CD45, FITC-conjugated | Thermo Fisher Scientific | Cat# 11-0459-42; RRID: AB_10852703 |
| Anti-human CD45, PE-conjugated | Thermo Fisher Scientific | Cat# 12-0459-42; RRID: AB_1724079 |
| Anti-human CD45, APC/Cy7-conjugated | BioLegend | Cat# 368516; RRID: AB_2566376 |
| Anti-human CD57 (HNK-1), PE/Cy7-conjugated | BioLegend | Cat# 359624; RRID: AB_2632689 |
| Anti-human CD235a, FITC-conjugated | Thermo Fisher Scientific | Cat# 11-9987-82; RRID: AB_465477 |
| Anti-human CD235a, PE-conjugated | Thermo Fisher Scientific | Cat# 12-9987-82; RRID: AB_466300 |
| Anti-human CD235a, APC/Cy7-conjugated | BioLegend | Cat# 349116; RRID: AB_2650978 |
| Anti-human CD271 (NGFR), PerCP/Cy5.5-conjugated | BioLegend | Cat# 345111; RRID: AB_11204078 |
| Anti-human ERBB3, PE-conjugated | BioLegend | Cat# 324706; RRID: AB_2099569 |
| Goat anti-Mouse IgG1 Cross-Adsorbed Secondary Antibody, Alexa Fluor 488 | Thermo Fisher Scientific (Invitrogen) | Cat# A-21121; RRID: AB_2535764 |
| Goat anti-Mouse IgG1 Cross-Adsorbed Secondary Antibody, Alexa Fluor 568 | Thermo Fisher Scientific (Invitrogen) | Cat# A-21124; RRID: AB_2535766 |
| Goat anti-Mouse IgG2a Cross-Adsorbed Secondary Antibody, Alexa Fluor 488 | Thermo Fisher Scientific (Invitrogen) | Cat# A-21131; RRID: AB_2535771 |
| Goat anti-Mouse IgG2a Cross-Adsorbed Secondary Antibody, Alexa Fluor 568 | Thermo Fisher Scientific (Invitrogen) | Cat# A-21134; RRID: AB_2535773 |
| Goat anti-Mouse IgG2a Cross-Adsorbed Secondary Antibody, Alexa Fluor 647 | Thermo Fisher Scientific (Invitrogen) | Cat# A-21241; RRID: AB_2535810 |
| Goat anti-Mouse IgG2b Cross-Adsorbed Secondary Antibody, Alexa Fluor 488 | Thermo Fisher Scientific (Invitrogen) | Cat# A-21141; RRID: AB_2535778 |
| Goat anti-Mouse IgG, IgM (H+L) Secondary Antibody, Alexa Fluor 488 | Thermo Fisher Scientific (Invitrogen) | Cat# A-10680; RRID: AB_2534062 |
| Goat anti-Rabbit IgG (H+L) Cross-Adsorbed Secondary Antibody, Alexa Fluor 488 | Thermo Fisher Scientific (Invitrogen) | Cat# A-11008; RRID: AB_143165 |
| **Biological samples** |  |  |
| Human fetal skeletal muscle (gestational weeks 5–24) | Novogenix; UCLA CFAR; NDRI | IRB #20-000197; IRB #15-000959 |
| Human juvenile and adult skeletal muscle | Novogenix; UCLA CFAR; NDRI | IRB #20-000197; IRB #15-000959 |
| **Chemicals, peptides, and recombinant proteins** |  |  |
| Collagenase, Type 2 (Collagenase II) | Worthington Biochemical Corporation | Cat# LS004177 |
| Collagenase, Type IV (Collagenase IV) | Thermo Fisher Scientific (Gibco) | Cat# 17104019 |
| CTS Essential 6 (E6) Medium | Thermo Fisher Scientific (Gibco) | Cat# A4238501 |
| Dispase II | Thermo Fisher Scientific (Gibco) | Cat# 17105041 |
| DMEM, high glucose medium | Thermo Fisher Scientific (Gibco) | Cat# 11965092 |
| DMEM/F-12, HEPES medium | Thermo Fisher Scientific (Gibco) | Cat# 11330032 |
| Fetal bovine serum (FBS) | Thermo Fisher Scientific (Gibco) | Cat# 16000044 |
| Human Collagen Type V (native purified protein) | Rockland Immunochemicals | Cat# 009-001-107 |
| Matrigel hESC-Qualified Matrix | Corning | Cat# 354277 |
| N2 Supplement (100X) | Thermo Fisher Scientific (Gibco) | Cat# 17502048 |
| Native Human Collagen I protein | Abcam | Cat# ab7533 |
| Native Human Collagen IV protein | Abcam | Cat# ab7536 |
| Native Human Collagen VI protein | Abcam | Cat# ab7538 |
| Purified COL6A6 protein | Mybiosource | Cat# MBS537750 |
| SkGM-2 Skeletal Muscle Cell Growth Medium-2 BulletKit | Lonza | Cat# CC-3245 |
| Sodium dodecyl sulfate (SDS) | Thermo Fisher Scientific (Gibco) | Cat# 15525017 |
| StemPro-34 SFM (1X) medium | Thermo Fisher Scientific (Gibco) | Cat# 10639011 |
| TrypLE Express Enzyme (1X) | Thermo Fisher Scientific (Gibco) | Cat# 12605010 |
| VECTASHIELD Antifade Mounting Medium with DAPI (10 mL) | Vector Laboratories | Cat# H-1200-10 |
| **Deposited data** |  |  |
| Human developmental skeletal muscle proteomics raw and processed data | This paper | ProteomeXchange/PRIDE: |
| Human skeletal muscle scRNA-seq atlas | Xi et al., 2020 | GEO: GSE147457 |
| **Software and algorithms** |  |  |
| Fiji / ImageJ | Schindelin et al., 2012 | RRID: SCR_002285; https://fiji.sc/ |
| GraphPad Prism | GraphPad Software | RRID: SCR_002798; https://www.graphpad.com/ |
| MSFragger / FragPipe | Kong et al., 2017 | RRID: SCR_020323; https://fragpipe.nesvilab.org/ |
| MetaboAnalyst | Xia Lab (McGill University) | RRID: SCR_015539; https://www.metaboanalyst.ca/ |
| R | The R Project for Statistical Computing | RRID: SCR_001905; https://www.r-project.org/ |
| proDA (R package) | Ahlmann-Eltze and Anders | https://github.com/const-ae/proDA |
| ZEISS ZEN 3.1 (blue edition) and ZEN 2.6 Pro (blue edition) | Carl Zeiss Microscopy | RRID: SCR_013672; https://www.zeiss.com/microscopy/en/products/software/zeiss-zen.html |
| **Other** |  |  |
| Keyence BZ-X800 All-in-One Fluorescence Microscope | Keyence | N/A |
| Nikon AX R Confocal Microscope with NSPARC | Nikon Instruments | N/A |
| ZEISS LSM 880 Confocal Microscope with 2-Photon | Carl Zeiss Microscopy | N/A |

## Notes

https://github.com/dphelzer/Gibbs_COL6A6

