## Supplemental Table 1 for "A stage-resolved proteomic atlas of developing human muscle identifies COL6A6 as an instructive niche component that supports PAX7⁺ progenitors"

| Gene | ID | s1_11 | s1_12 | s1_13 | s1_14 | s1_15 |
| --- | --- | --- | --- | --- | --- | --- |
| A1BG | P04217 | 0 | 0 | 0 | 0 | 0 |
| A1BG | P04217-2 | 0 | 0 | 0 | 0 | 0 |
| A2M | P01023 | 0 | 155091.657 | 487111.294 | 235190.16 | 0 |
| A2ML1 | A8K2U0 | 0 | 0 | 0 | 0 | 0 |
| AAAS | Q9NRG9-2 | 0 | 34620.727 | 40788.47 | 0 | 0 |
| AAAS | Q9NRG9 | 0 | 0 | 31737.326 | 0 | 0 |
| AADACL4 | Q5VUY2 | 0 | 0 | 0 | 0 | 0 |
| AAGAB | Q6PD74 | 0 | 0 | 0 | 0 | 0 |
| AAK1 | Q2M2I8-2 | 0 | 0 | 0 | 0 | 0 |
| AAMDC | Q9H7C9 | 0 | 0 | 0 | 0 | 0 |
| AAMDC | Q9H7C9-2 | 0 | 0 | 0 | 0 | 0 |
| AAMP | Q13685 | 0 | 0 | 0 | 0 | 0 |
| AAR2 | Q9Y312 | 0 | 118332.234 | 0 | 98935.695 | 0 |
| AARS1 | P49588 | 295083.66 | 251205.53 | 365814.75 | 223532.05 | 0 |
| AARS1 | P49588-2 | 0 | 34752.336 | 50761.387 | 0 | 0 |
| AARS2 | Q5JTZ9 | 0 | 0 | 0 | 0 | 0 |
| AARSD1 | Q9BTE6-3 | 379534.88 | 0 | 0 | 185929.02 | 0 |
| AASDHPPT | Q9NRN7 | 0 | 275428.53 | 383799.1 | 324974.84 | 0 |
| AASS | Q9UDR5 | 0 | 267900.84 | 0 | 180354.83 | 0 |
| AATF | Q9NY61 | 0 | 0 | 0 | 0 | 0 |
| ABAT | P80404 | 0 | 144664.06 | 173948.64 | 143840.67 | 0 |
| ABCA8 | O94911-3 | 0 | 0 | 0 | 0 | 0 |
| ABCB6 | Q9NP58-4 | 0 | 0 | 0 | 0 | 0 |
| ABCB7 | O75027-2 | 0 | 0 | 21120.55 | 0 | 0 |
| ABCB8 | Q9NUT2-2 | 0 | 0 | 0 | 0 | 0 |
| ABCC1 | P33527-2 | 0 | 0 | 0 | 0 | 0 |
| ABCC9 | O60706-2 | 0 | 0 | 0 | 0 | 0 |
| ABCD1 | P33897 | 0 | 0 | 0 | 0 | 0 |
| ABCD3 | P28288 | 0 | 0 | 0 | 0 | 0 |
| ABCE1 | P61221 | 0 | 643208.728 | 520368.33 | 490323.508 | 0 |
| ABCF1 | Q8NE71-2 | 65512.586 | 117109.805 | 0 | 0 | 0 |
| ABCF2 | Q9UG63-2 | 0 | 0 | 0 | 0 | 0 |
| ABCF3 | Q9NUQ8 | 0 | 107092.94 | 0 | 121455.64 | 0 |
| ABCF3 | Q9NUQ8-2 | 0 | 0 | 0 | 0 | 0 |
| ABHD10 | Q9NUJ1 | 393050.06 | 282606.57 | 462965.24 | 226023.53 | 0 |
| ABHD10 | Q9NUJ1-3 | 0 | 0 | 0 | 0 | 0 |
| ABHD11 | Q8NFV4-4 | 0 | 69330.88 | 0 | 0 | 0 |
| ABHD12 | Q8N2K0-2 | 0 | 0 | 0 | 0 | 0 |
| ABHD14B | Q96IU4 | 0 | 0 | 0 | 0 | 0 |
| ABHD16A | O95870-2 | 0 | 0 | 0 | 0 | 0 |
| ABI1 | Q8IZP0-10 | 0 | 85526.875 | 0 | 88155.34 | 0 |
| ABI1 | Q8IZP0-11 | 0 | 0 | 0 | 0 | 0 |
| ABI2 | Q9NYB9-2 | 0 | 0 | 0 | 0 | 0 |

| Gene | ID | s1_11 | s1_12 | s1_13 | s1_14 | s1_15 |
| --- | --- | --- | --- | --- | --- | --- |
| ABI3BP | Q7Z7G0 | 0 | 0 | 50183.59 | 0 | 0 |
| ABLIM1 | O14639-2 | 0 | 0 | 0 | 0 | 0 |
| ABLIM2 | Q6H8Q1-9 | 0 | 0 | 0 | 0 | 0 |
| ABLIM2 | Q6H8Q1-2 | 0 | 0 | 0 | 0 | 0 |
| ABLIM3 | O94929-2 | 0 | 0 | 0 | 0 | 0 |
| ABLIM3 | O94929 | 0 | 0 | 0 | 0 | 0 |
| ABR | Q12979-2 | 0 | 0 | 0 | 0 | 0 |
| ABRA | Q8N0Z2 | 0 | 0 | 0 | 0 | 0 |
| ABRACL | Q9P1F3 | 0 | 0 | 0 | 0 | 0 |
| ABRAXAS2 | Q15018 | 0 | 0 | 0 | 0 | 0 |
| ACAA1 | P09110 | 0 | 118723.58 | 0 | 91850.31 | 0 |
| ACAA1 | P09110-2 | 0 | 0 | 0 | 0 | 0 |
| ACAA2 | P42765 | 465124.747 | 667794.55 | 465285.226 | 634844.709 | 0 |
| ACACA | Q13085-2 | 0 | 0 | 0 | 0 | 0 |
| ACACA | Q13085 | 0 | 0 | 0 | 0 | 0 |
| ACACB | O00763-2 | 0 | 0 | 0 | 0 | 0 |
| ACAD8 | Q9UKU7 | 0 | 117586.7 | 0 | 117109.945 | 0 |
| ACAD8 | Q9UKU7-3 | 0 | 37704.508 | 38544.426 | 0 | 0 |
| ACAD9 | Q9H845 | 0 | 102424.14 | 0 | 0 | 0 |
| ACADM | P11310-2 | 511362.56 | 460896.717 | 57214.83 | 362139.34 | 0 |
| ACADS | P16219 | 0 | 0 | 0 | 0 | 0 |
| ACADSB | P45954-2 | 0 | 79130.67 | 0 | 89974.625 | 0 |
| ACADVL | P49748-3 | 37320.246 | 240913.47 | 272739.45 | 162258.5 | 0 |
| ACAN | P16112-2 | 0 | 1057643.48 | 2880538.7 | 2279832.93 | 0 |
| ACAN | P16112 | 0 | 178316.42 | 897511.96 | 545643.58 | 0 |
| ACAP2 | Q15057 | 0 | 88308.07 | 0 | 105683.46 | 0 |
| ACAT1 | P24752 | 460294.94 | 330182.27 | 605089.715 | 236079.6 | 0 |
| ACAT1 | P24752-2 | 0 | 0 | 0 | 0 | 0 |
| ACAT2 | Q9BWD1 | 991289.18 | 1101554.668 | 426780.73 | 809338.876 | 0 |
| ACBD3 | Q9H3P7 | 0 | 86432.55 | 0 | 80428.555 | 0 |
| ACHE | P22303 | 0 | 0 | 0 | 0 | 0 |
| ACIN1 | Q9UKV3 | 361814.27 | 191349.507 | 376640.643 | 226808.764 | 0 |
| ACLY | P53396-2 | 388521.6 | 446443.996 | 707106.556 | 491945.77 | 0 |
| ACO1 | P21399 | 245979.31 | 564355.284 | 328747.709 | 594604.569 | 0 |
| ACO2 | Q99798 | 704696.56 | 404024.26 | 770020.625 | 454800.658 | 0 |
| ACOT1 | Q86TX2 | 0 | 103599.65 | 0 | 69361.47 | 0 |
| ACOT13 | Q9NPJ3-2 | 0 | 141510.69 | 206309.805 | 116856.71 | 0 |
| ACOT2 | P49753 | 0 | 88280.38 | 0 | 69361.47 | 0 |
| ACOT7 | O00154-4 | 912726.44 | 192438.03 | 470004.12 | 216590.86 | 0 |
| ACOT9 | Q9Y305-2 | 0 | 104851.79 | 0 | 228534.56 | 0 |
| ACOX1 | Q15067 | 0 | 89990.38 | 0 | 0 | 0 |
| ACOX3 | O15254-2 | 0 | 0 | 0 | 0 | 0 |
| ACP1 | P24666 | 34102.91 | 381825.78 | 63128.73 | 147893.12 | 0 |

| Gene | ID | s1_11 | s1_12 | s1_13 | s1_14 | s1_15 |
| --- | --- | --- | --- | --- | --- | --- |
| ACP1 | P24666-2 | 0 | 334780.47 | 0 | 148281.19 | 0 |
| ACP2 | P11117 | 0 | 0 | 0 | 0 | 0 |
| ACP3 | P15309-2 | 0 | 0 | 0 | 0 | 0 |
| ACSF2 | Q96CM8-2 | 0 | 112831.2 | 177611.66 | 114360.05 | 0 |
| ACSF3 | Q4G176 | 0 | 85921.195 | 0 | 0 | 0 |
| ACSL1 | P33121 | 37784.508 | 0 | 0 | 0 | 0 |
| ACSL3 | O95573 | 0 | 0 | 32686.76 | 0 | 0 |
| ACSS1 | Q9NUB1-2 | 0 | 0 | 0 | 0 | 0 |
| ACSS2 | Q9NR19-2 | 0 | 100800.39 | 0 | 100572.35 | 0 |
| ACSS3 | Q9H6R3 | 0 | 0 | 0 | 0 | 0 |
| ACTA1 | P68133 | 17301429.5 | 10264221.16 | 32804108.38 | 12404160.95 | 10654836.84 |
| ACTA2 | P62736 | 23152592.2 | 11732663.5 | 48770648.1 | 15878444.8 | 12111725.5 |
| ACTB | P60709 | 134741715.3 | 191215994.1 | 143503001.8 | 133415526 | 5274237.6 |
| ACTBL2 | Q562R1 | 57332539.62 | 7399428.8 | 100837940 | 14457232.75 | 947114.4 |
| ACTC1 | P68032 | 25537608 | 12603809.4 | 49792690.66 | 16635055.6 | 12706957.88 |
| ACTG1 | P63261 | 132622891.8 | 187475521.6 | 141297020 | 140546663 | 5328150.5 |
| ACTG2 | P63267 | 22879282 | 11450539.6 | 51114302.75 | 14300327.4 | 7629215.88 |
| ACTG2 | P63267-2 | 2756708.2 | 1009602.9 | 1185909 | 3352686.2 | 4819929 |
| ACTL6A | O96019 | 525502.97 | 378318.703 | 324026.372 | 405500.969 | 0 |
| ACTN1 | P12814 | 2578956.63 | 2553743.23 | 4245980.88 | 2962107.9 | 550463.47 |
| ACTN1 | P12814-2 | 2557371.43 | 2453203.2 | 4272716.74 | 2884677.47 | 550463.47 |
| ACTN2 | P35609 | 2435664.16 | 1561580.1 | 2268771.64 | 1152800.36 | 1380195.69 |
| ACTN2 | P35609-2 | 2400984.2 | 1559567.75 | 2257767.55 | 1165313.36 | 1345152.5 |
| ACTN3 | Q08043 | 980258.84 | 872124.614 | 1414978.24 | 900216.116 | 424593.6 |
| ACTN4 | O43707 | 1723513.53 | 1967898.264 | 2732790.85 | 2391760.68 | 153763.55 |
| ACTR10 | Q9NZ32 | 0 | 274683.56 | 427233.34 | 227911.75 | 0 |
| ACTR1A | P61163 | 903883.44 | 576658.98 | 1284346.463 | 817701.97 | 0 |
| ACTR1B | P42025 | 897792 | 442159.056 | 1203396.21 | 512859.2 | 0 |
| ACTR2 | P61160-2 | 337799.3 | 532261.236 | 492806.593 | 522634 | 0 |
| ACTR2 | P61160 | 0 | 0 | 41349.32 | 62662.66 | 0 |
| ACTR3 | P61158 | 369348.84 | 867423.635 | 593340.456 | 752961.849 | 0 |
| ACTR6 | Q9GZN1-2 | 0 | 0 | 0 | 0 | 0 |
| ACY1 | Q03154 | 0 | 98740.49 | 0 | 94322.42 | 0 |
| ACY1 | Q03154-3 | 0 | 0 | 0 | 0 | 0 |
| ACYP1 | P07311 | 0 | 0 | 0 | 0 | 0 |
| ACYP2 | P14621 | 0 | 0 | 0 | 0 | 0 |
| ADAM10 | O14672 | 0 | 0 | 0 | 0 | 0 |
| ADAM22 | Q9P0K1-2 | 0 | 0 | 0 | 0 | 0 |
| ADAM9 | Q13443-2 | 0 | 0 | 0 | 0 | 0 |
| ADAMTSL1 | Q8N6G6 | 0 | 0 | 0 | 0 | 0 |
| ADAMTSL4 | Q6UY14-2 | 0 | 0 | 0 | 0 | 0 |
| ADAR | P55265-4 | 325149.624 | 406194.71 | 666771.24 | 265886.314 | 0 |
| ADAR | P55265-2 | 0 | 0 | 0 | 0 | 0 |

| Gene | ID | s1_11 | s1_12 | s1_13 | s1_14 | s1_15 |
|---|---|---|---|---|---|---|
| ADCY2 | Q08462-2 | 0 | 0 | 0 | 0 | 0 |
| ADCY6 | O43306-2 | 0 | 0 | 0 | 0 | 0 |
| ADD1 | P35611-3 | 0 | 155056 | 367078.2 | 210450.31 | 0 |
| ADD1 | P35611-2 | 0 | 40461.402 | 50703.176 | 0 | 0 |
| ADD2 | P35612 | 0 | 0 | 0 | 0 | 0 |
| ADD2 | P35612-2 | 0 | 0 | 0 | 0 | 0 |
| ADD3 | Q9UEY8-2 | 360952.22 | 366078.594 | 449605.955 | 384841.57 | 0 |
| ADGRA2 | Q96PE1-2 | 0 | 0 | 0 | 0 | 0 |
| ADGRB2 | O60241-2 | 0 | 0 | 0 | 0 | 0 |
| ADGRE5 | P48960-2 | 0 | 0 | 40284.227 | 0 | 0 |
| ADGRG2 | Q8IZP9-10 | 0 | 0 | 0 | 0 | 0 |
| ADGRL1 | O94910-2 | 0 | 0 | 0 | 0 | 0 |
| ADGRL2 | O95490-2 | 0 | 100898.86 | 39824.527 | 140922.72 | 0 |
| ADGRL3 | Q9HAR2-2 | 0 | 0 | 0 | 0 | 0 |
| ADH1 | P00330 | 5930966.5 | 1396946.77 | 2818359.275 | 1118096.14 | 5348523.22 |
| ADH1B | P00325 | 0 | 0 | 0 | 0 | 0 |
| ADH5 | P11766 | 707106.648 | 347947.333 | 663362.424 | 470209.405 | 0 |
| ADHFE1 | Q8IWW8 | 0 | 0 | 0 | 0 | 0 |
| ADI1 | Q9BV57 | 0 | 0 | 0 | 0 | 0 |
| ADIPOQ | Q15848 | 0 | 0 | 0 | 0 | 0 |
| ADIRF | Q15847 | 0 | 0 | 0 | 0 | 0 |
| ADK | P55263-2 | 0 | 251617.69 | 0 | 223320.44 | 0 |
| ADNP | Q9H2P0 | 128797.125 | 94410.332 | 154813.83 | 76910.188 | 0 |
| ADPGK | Q9BRR6-2 | 0 | 131909.22 | 0 | 0 | 0 |
| ADPRHL1 | Q8NDY3 | 0 | 0 | 0 | 0 | 0 |
| ADPRHL1 | Q8NDY3-2 | 0 | 0 | 0 | 0 | 0 |
| ADPRM | Q3LIE5-3 | 0 | 0 | 0 | 0 | 0 |
| ADPRS | Q9NX46 | 0 | 116891.15 | 0 | 75777.24 | 0 |
| ADRM1 | Q16186 | 0 | 233045.413 | 203002.72 | 216382.7 | 0 |
| ADSL | P30566 | 0 | 214592.5 | 0 | 143953.95 | 0 |
| ADSS1 | Q8N142 | 0 | 0 | 0 | 0 | 0 |
| ADSS1 | Q8N142-2 | 0 | 0 | 0 | 0 | 0 |
| ADSS2 | P30520 | 182514.88 | 210312.92 | 204282.42 | 227380.28 | 0 |
| AEBP1 | Q8IUX7 | 0 | 63944.65 | 289782.06 | 80507.55 | 0 |
| AEBP1 | Q8IUX7-2 | 0 | 0 | 0 | 0 | 0 |
| AFAP1 | Q8N556-2 | 0 | 0 | 0 | 0 | 0 |
| AFAP1L1 | Q8TED9-2 | 0 | 0 | 0 | 0 | 0 |
| AFAP1L2 | Q8N4X5-2 | 0 | 0 | 0 | 0 | 0 |
| AFDN | P55196-1 | 0 | 187551.33 | 0 | 153044.8 | 0 |
| AFG3L2 | Q9Y4W6 | 49260.875 | 0 | 30584.223 | 22539.83 | 0 |
| AFM | P43652 | 0 | 0 | 0 | 0 | 0 |
| AFP | P02771 | 0 | 202747.44 | 1345894.467 | 498057.31 | 0 |
| AGA | P20933 | 0 | 0 | 0 | 0 | 0 |

| Gene | ID | s1_11 | s1_12 | s1_13 | s1_14 | s1_15 |
| --- | --- | --- | --- | --- | --- | --- |
| AGAP1 | Q9UPQ3-2 | 0 | 0 | 0 | 0 | 0 |
| AGAP3 | Q96P47-2 | 0 | 106062.73 | 0 | 0 | 0 |
| AGFG1 | P52594-2 | 51459.863 | 49786.62 | 56581.5 | 0 | 0 |
| AGK | Q53H12 | 0 | 81967.78 | 87481.2 | 115323.75 | 0 |
| AGL | P35573 | 74113.5 | 104292.78 | 0 | 82264.45 | 0 |
| AGMAT | Q9BSE5 | 0 | 0 | 0 | 0 | 0 |
| AGO1 | Q9UL18 | 0 | 77148 | 0 | 93697.33 | 0 |
| AGO2 | Q9UKV8-2 | 0 | 79681.836 | 0 | 0 | 0 |
| AGPAT1 | Q99943 | 0 | 0 | 0 | 0 | 0 |
| AGPAT3 | Q9NRZ7-2 | 0 | 0 | 0 | 0 | 0 |
| AGPAT4 | Q9NRZ5 | 0 | 0 | 0 | 0 | 0 |
| AGPAT5 | Q9NUQ2 | 0 | 0 | 30686.697 | 0 | 0 |
| AGPS | O00116 | 0 | 57279.773 | 0 | 79031.94 | 0 |
| AGR2 | O95994 | 0 | 0 | 0 | 0 | 0 |
| AGRN | O00468-3 | 0 | 82772.27 | 220636.3 | 115046.016 | 0 |
| AGRN | O00468-6 | 29478.621 | 35805.81 | 47693.938 | 33823.97 | 0 |
| AGRN | O00468-2 | 0 | 0 | 0 | 0 | 0 |
| AGT | P01019 | 0 | 0 | 0 | 0 | 0 |
| AGTRAP | Q6RW13-2 | 0 | 0 | 0 | 0 | 0 |
| AHCTF1 | Q8WYP5-2 | 0 | 33750.797 | 67060.735 | 21617.469 | 0 |
| AHCY | P23526 | 441915.1 | 372001.38 | 519708.3 | 436212.2 | 0 |
| AHCYL1 | O43865 | 0 | 113631.03 | 0 | 85458.766 | 0 |
| AHCYL1 | O43865-2 | 0 | 0 | 0 | 0 | 0 |
| AHCYL2 | Q96HN2-2 | 0 | 0 | 0 | 0 | 0 |
| AHDC1 | Q5TGY3 | 0 | 0 | 0 | 0 | 0 |
| AHNAK | Q09666 | 383933.828 | 403453.046 | 1064341.94 | 680321.65 | 0 |
| AHNAK2 | Q8IVF2-3 | 0 | 0 | 42277.758 | 0 | 0 |
| AHR | P35869 | 0 | 0 | 0 | 0 | 0 |
| AHSA1 | O95433 | 1065170.9 | 632010.75 | 732929.94 | 701367 | 0 |
| AHSA1 | O95433-2 | 0 | 51972.07 | 47905.812 | 49515.285 | 0 |
| AHSG | P02765 | 0 | 0 | 412354.79 | 0 | 0 |
| AIDA | Q96BJ3 | 0 | 104926.53 | 0 | 84543.32 | 0 |
| AIF1 | P55008-2 | 0 | 0 | 0 | 0 | 0 |
| AIF1L | Q9BQI0-2 | 0 | 181715.415 | 0 | 184477.12 | 0 |
| AIFM1 | O95831-3 | 0 | 114206.29 | 23369.672 | 169644.35 | 0 |
| AIFM1 | O95831 | 0 | 44368.426 | 52047.14 | 69581.91 | 0 |
| AIMP1 | Q12904-2 | 224884.16 | 140944.52 | 336434.1 | 154094.262 | 0 |
| AIMP2 | Q13155 | 0 | 157692.45 | 249072.73 | 166200.45 | 0 |
| AIP | O00170 | 0 | 127654.66 | 0 | 0 | 0 |
| AK1 | P00568 | 644186.448 | 482274.06 | 640223.648 | 378931.56 | 0 |
| AK2 | P54819-2 | 605395.94 | 365025.264 | 390372.68 | 304646.136 | 0 |
| AK3 | Q9UIJ7 | 0 | 193759.05 | 0 | 0 | 0 |
| AK3 | Q9UIJ7-2 | 0 | 0 | 0 | 0 | 0 |

| Gene | ID | s1_11 | s1_12 | s1_13 | s1_14 | s1_15 |
|---|---|---|---|---|---|---|
| AKAP1 | Q92667 | 0 | 0 | 0 | 0 | 0 |
| AKAP10 | O43572 | 0 | 0 | 0 | 0 | 0 |
| AKAP12 | Q02952 | 493953.9 | 389227.41 | 788674.34 | 612019.902 | 0 |
| AKAP12 | Q02952-2 | 0 | 0 | 0 | 28580.479 | 0 |
| AKAP13 | Q12802-2 | 0 | 0 | 0 | 0 | 0 |
| AKAP17A | Q02040-2 | 0 | 0 | 0 | 0 | 0 |
| AKAP2 | Q9Y2D5-6 | 353465.53 | 178809.16 | 255510.23 | 195581.14 | 0 |
| AKAP2 | Q9Y2D5-4 | 70248.55 | 76122.26 | 68040.586 | 42501.855 | 0 |
| AKAP6 | Q13023 | 0 | 0 | 0 | 0 | 0 |
| AKAP8 | O43823 | 86822.375 | 52235.098 | 71578.59 | 63589.832 | 0 |
| AKAP8L | Q9ULX6 | 33625.598 | 43583.586 | 46351.13 | 0 | 0 |
| AKAP9 | Q99996-1 | 0 | 21346.652 | 0 | 0 | 0 |
| AKAP9 | Q99996-3 | 0 | 0 | 0 | 0 | 0 |
| AKR1A1 | P14550 | 593156.5 | 231456.23 | 618651.8 | 398163.09 | 0 |
| AKR1B1 | P15121 | 656380.99 | 554002.211 | 509437.706 | 459694.805 | 0 |
| AKR1B15 | C9JRZ8-2 | 0 | 0 | 66466.06 | 0 | 0 |
| AKR1C1 | Q04828 | 0 | 95467 | 0 | 118637.07 | 0 |
| AKR1C2 | P52895 | 0 | 108276.68 | 0 | 123826.32 | 0 |
| AKR1C3 | P42330 | 0 | 0 | 0 | 0 | 0 |
| AKR7A2 | O43488 | 381269.03 | 102850.92 | 687169.44 | 125186.305 | 0 |
| AKT1 | P31749 | 0 | 88920.91 | 0 | 116126.97 | 0 |
| AKT1 | P31749-2 | 0 | 0 | 0 | 0 | 0 |
| AKT1S1 | Q96B36-3 | 0 | 0 | 0 | 0 | 0 |
| AKT2 | P31751 | 0 | 0 | 0 | 106747.445 | 0 |
| AKT3 | Q9Y243-2 | 0 | 0 | 0 | 0 | 0 |
| ALAD | P13716 | 0 | 0 | 0 | 0 | 0 |
| ALB | P02768 | 1826206.515 | 1254124.135 | 9650950.81 | 1853373.473 | 815968.04 |
| ALB | P02769 | 505370.73 | 1707294.159 | 3414335.67 | 518601.975 | 0 |
| ALCAM | Q13740-2 | 0 | 292000.44 | 240973.652 | 396236.4 | 0 |
| ALDH16A1 | Q8IZ83-3 | 0 | 44451.33 | 0 | 0 | 0 |
| ALDH18A1 | P54886 | 0 | 307046.94 | 377687.03 | 314835.38 | 0 |
| ALDH18A1 | P54886-2 | 0 | 44432.81 | 54676.66 | 38172.24 | 0 |
| ALDH1A1 | P00352 | 0 | 475513.62 | 558118.45 | 642988.8 | 0 |
| ALDH1A2 | O94788 | 264684.34 | 319284.8 | 164878.4 | 300162.47 | 0 |
| ALDH1A2 | O94788-2 | 0 | 0 | 0 | 0 | 0 |
| ALDH1A3 | P47895 | 0 | 0 | 0 | 0 | 0 |
| ALDH1B1 | P30837 | 386378.2 | 126329.76 | 299055.12 | 209418.05 | 0 |
| ALDH1L1 | O75891-3 | 0 | 0 | 0 | 0 | 0 |
| ALDH1L2 | Q3SY69 | 0 | 0 | 0 | 0 | 0 |
| ALDH2 | P05091 | 578862.75 | 312034.007 | 647639.895 | 470131.544 | 0 |
| ALDH2 | P05091-2 | 0 | 0 | 0 | 0 | 0 |
| ALDH3A2 | P51648-2 | 0 | 103556.01 | 35095.45 | 185784.31 | 0 |
| ALDH4A1 | P30038 | 0 | 223784.16 | 0 | 149320.77 | 0 |

| Gene | ID | s1_11 | s1_12 | s1_13 | s1_14 | s1_15 |
| --- | --- | --- | --- | --- | --- | --- |
| ALDH4A1 | P30038-2 | 0 | 0 | 0 | 0 | 0 |
| ALDH5A1 | P51649 | 0 | 120379.34 | 0 | 89346.766 | 0 |
| ALDH5A1 | P51649-2 | 0 | 0 | 0 | 0 | 0 |
| ALDH6A1 | Q02252-2 | 393785.72 | 109573.945 | 209096.08 | 119050.85 | 0 |
| ALDH7A1 | P49419-2 | 444075.53 | 530334.49 | 660123.396 | 376154.765 | 0 |
| ALDH9A1 | P49189 | 0 | 181593.31 | 514437.84 | 161022.56 | 0 |
| ALDH9A1 | P49189-2 | 0 | 0 | 0 | 0 | 0 |
| ALDOA | P00883 | 5649795.6 | 2256942.67 | 6483150.79 | 2697619.04 | 1000113.384 |
| ALDOA | P04075 | 7186564.41 | 2795454.52 | 8599694.758 | 3223248.95 | 1496079.182 |
| ALDOA | P04075-2 | 7430538.94 | 2923058.11 | 8744715.58 | 3618987.32 | 1575478.21 |
| ALDOB | P05062 | 0 | 0 | 0 | 0 | 0 |
| ALDOC | P09972 | 1792677.77 | 550219.55 | 1768281.643 | 888084.12 | 0 |
| ALG1 | Q9BT22 | 0 | 0 | 0 | 0 | 0 |
| ALG11 | Q2TAA5 | 0 | 0 | 0 | 0 | 0 |
| ALG12 | Q9BV10 | 0 | 0 | 0 | 0 | 0 |
| ALG2 | Q9H553 | 0 | 0 | 0 | 0 | 0 |
| ALG3 | Q92685-2 | 0 | 0 | 0 | 0 | 0 |
| ALG6 | Q9Y672 | 0 | 0 | 0 | 0 | 0 |
| ALG9 | Q9H6U8-2 | 0 | 0 | 0 | 0 | 0 |
| ALG9 | Q9H6U8-3 | 0 | 0 | 0 | 0 | 0 |
| ALKBH4 | Q9NXW9 | 0 | 0 | 0 | 0 | 0 |
| ALKBH5 | Q6P6C2-1 | 0 | 135334.56 | 0 | 160383.36 | 0 |
| ALOX12B | O75342 | 0 | 0 | 0 | 0 | 0 |
| ALPK3 | Q96L96 | 0 | 0 | 0 | 0 | 0 |
| ALPL | P05186 | 0 | 0 | 0 | 0 | 0 |
| ALPL | P05186-2 | 0 | 0 | 0 | 0 | 0 |
| ALS2 | Q96Q42 | 0 | 0 | 0 | 0 | 0 |
| ALX4 | Q9H161 | 0 | 0 | 0 | 0 | 0 |
| ALYREF | Q86V81 | 832186.76 | 458738.25 | 940261.327 | 642840.537 | 0 |
| AMBP | P02760 | 30002.05 | 107151.1 | 706170.965 | 190777.47 | 0 |
| AMFR | Q9UKV5 | 0 | 0 | 0 | 0 | 0 |
| AMPD1 | P23109-2 | 79970.06 | 0 | 0 | 0 | 0 |
| AMPD2 | Q01433 | 0 | 0 | 0 | 0 | 0 |
| AMPH | P49418-2 | 0 | 79003.4 | 0 | 114747.27 | 0 |
| ANAPC1 | Q9H1A4 | 0 | 0 | 0 | 0 | 0 |
| ANAPC16 | Q96DE5 | 0 | 0 | 0 | 0 | 0 |
| ANAPC2 | Q9UJX6-2 | 0 | 0 | 0 | 0 | 0 |
| ANAPC4 | Q9UJX5-2 | 0 | 0 | 0 | 0 | 0 |
| ANAPC5 | Q9UJX4-3 | 0 | 0 | 0 | 0 | 0 |
| ANAPC7 | Q9UJX3-2 | 0 | 0 | 0 | 0 | 0 |
| ANG | P03950 | 0 | 0 | 0 | 0 | 0 |
| ANGPTL2 | Q9UKU9 | 0 | 0 | 0 | 0 | 0 |
| ANGPTL6 | Q8NI99 | 0 | 0 | 0 | 0 | 0 |

| Gene | ID | s1_11 | s1_12 | s1_13 | s1_14 | s1_15 |
|---|---|---|---|---|---|---|
| ANGPTL7 | O43827 | 0 | 0 | 0 | 0 | 0 |
| ANK1 | P16157-17 | 40550.758 | 0 | 0 | 0 | 0 |
| ANK1 | P16157-3 | 41147.164 | 0 | 0 | 0 | 0 |
| ANK2 | Q01484 | 0 | 0 | 0 | 0 | 0 |
| ANK2 | Q01484-7 | 0 | 0 | 0 | 0 | 0 |
| ANK2 | Q01484-5 | 0 | 0 | 0 | 0 | 0 |
| ANK3 | Q12955 | 0 | 23124.775 | 0 | 0 | 0 |
| ANKFY1 | Q9P2R3-4 | 0 | 145987.567 | 279867.13 | 151979.48 | 0 |
| ANKFY1 | Q9P2R3-2 | 0 | 0 | 31102.195 | 34531.355 | 0 |
| ANKHD1 | Q8IWZ3-4 | 0 | 183754.753 | 44787.902 | 170886.19 | 0 |
| ANKHD1 | Q8IWZ3-3 | 0 | 0 | 0 | 0 | 0 |
| ANKMY2 | Q8IV38 | 0 | 100229.7 | 0 | 80331.86 | 0 |
| ANKRD13A | Q8IZ07 | 0 | 0 | 0 | 0 | 0 |
| ANKRD17 | O75179-2 | 0 | 159018.987 | 44502.848 | 133653.36 | 0 |
| ANKRD2 | Q9GZV1 | 0 | 0 | 0 | 0 | 0 |
| ANKRD2 | Q9GZV1-2 | 0 | 0 | 0 | 0 | 0 |
| ANKRD27 | Q96NW4 | 0 | 0 | 0 | 0 | 0 |
| ANKRD28 | O15084-1 | 0 | 0 | 0 | 0 | 0 |
| ANKRD6 | Q9Y2G4-1 | 0 | 0 | 0 | 0 | 0 |
| ANKS1A | Q92625 | 0 | 0 | 0 | 0 | 0 |
| ANLN | Q9NQW6-2 | 0 | 0 | 0 | 0 | 0 |
| ANO10 | Q9NW15-5 | 0 | 0 | 19750.941 | 0 | 0 |
| ANO6 | Q4KMQ2-2 | 0 | 0 | 20149.402 | 0 | 0 |
| ANP32A | P39687 | 4520614.54 | 1743769.76 | 2861097.48 | 2322408.04 | 41489.848 |
| ANP32B | Q92688-2 | 6615761.2 | 1507955.55 | 3352448.115 | 2858733.64 | 45457.21 |
| ANP32E | Q9BTT0 | 986346.82 | 1717184.78 | 761487.401 | 1413453.486 | 0 |
| ANPEP | P15144 | 0 | 0 | 0 | 0 | 0 |
| ANTXR2 | P58335-4 | 0 | 0 | 0 | 0 | 0 |
| ANXA1 | P04083 | 0 | 231698.8 | 673088.05 | 266231.34 | 0 |
| ANXA11 | P50995-2 | 0 | 154730.871 | 58651.008 | 179110.018 | 0 |
| ANXA2 | P07355 | 719578.845 | 1150289.811 | 3237134.04 | 1927289.054 | 0 |
| ANXA3 | P12429 | 0 | 0 | 0 | 0 | 0 |
| ANXA4 | P09525 | 173079.7 | 199983.33 | 431862.69 | 197009.94 | 0 |
| ANXA5 | P08758 | 731267.8 | 991624.195 | 1966428.1 | 1686003.34 | 0 |
| ANXA6 | P08133 | 1120107 | 1977389.266 | 3613681.52 | 3609562.59 | 0 |
| ANXA7 | P20073-2 | 269984.22 | 143494.51 | 373659.882 | 222941.72 | 0 |
| ANXA8 | P13928 | 0 | 0 | 0 | 0 | 0 |
| ANXA8 | P13928-3 | 0 | 0 | 0 | 0 | 0 |
| ANXA8L1 | Q5VT79 | 0 | 0 | 0 | 0 | 0 |
| AOC3 | Q16853 | 0 | 0 | 0 | 0 | 0 |
| AOC3 | Q16853-2 | 0 | 0 | 0 | 0 | 0 |
| AP1B1 | Q10567-3 | 255668.52 | 253010.75 | 813427 | 353240.25 | 0 |
| AP1B1 | Q10567-2 | 0 | 0 | 68413.44 | 51314.61 | 0 |

| Gene | ID | s1_11 | s1_12 | s1_13 | s1_14 | s1_15 |
| --- | --- | --- | --- | --- | --- | --- |
| AP1G1 | O43747-2 | 0 | 117683.016 | 0 | 115726.914 | 0 |
| AP1M1 | Q9BXS5-2 | 0 | 159110.28 | 43428.023 | 175523.8 | 0 |
| AP1S1 | P61966 | 0 | 0 | 0 | 0 | 0 |
| AP1S2 | P56377 | 0 | 0 | 0 | 0 | 0 |
| AP2A1 | O95782-2 | 244754.11 | 445765.09 | 471706.68 | 549106.694 | 0 |
| AP2A2 | O94973-2 | 1050927.36 | 615449.3 | 747069.6 | 651551.8 | 0 |
| AP2A2 | O94973 | 0 | 0 | 107173.375 | 76362.555 | 0 |
| AP2B1 | P63010-2 | 257404.75 | 240734.55 | 727507.44 | 462672.82 | 0 |
| AP2M1 | Q96CW1-2 | 0 | 303672.333 | 658041.943 | 398146.366 | 0 |
| AP2S1 | P53680 | 0 | 155340.06 | 398953.44 | 317363.751 | 0 |
| AP2S1 | P53680-2 | 0 | 29393.438 | 22362.26 | 0 | 0 |
| AP3B1 | O00203 | 0 | 187300.48 | 0 | 206779.72 | 0 |
| AP3B1 | O00203-3 | 0 | 32217.22 | 44040.875 | 0 | 0 |
| AP3D1 | O14617-5 | 0 | 196538.12 | 0 | 166738.2 | 0 |
| AP3D1 | O14617-2 | 0 | 0 | 0 | 0 | 0 |
| AP3D1 | O14617-4 | 0 | 0 | 26388.922 | 0 | 0 |
| AP3M1 | Q9Y2T2 | 0 | 175121.39 | 0 | 189529.4 | 0 |
| AP3M2 | P53677-2 | 0 | 0 | 0 | 0 | 0 |
| AP3S1 | Q92572 | 0 | 0 | 0 | 0 | 0 |
| APAF1 | O14727-4 | 0 | 0 | 0 | 0 | 0 |
| APCS | P02743 | 0 | 0 | 0 | 0 | 0 |
| APEH | P13798 | 0 | 244119.06 | 0 | 179023.84 | 0 |
| APEX1 | P27695 | 783624.574 | 944328 | 782167.333 | 955559.555 | 0 |
| API5 | Q9BZZ5-2 | 321308.1 | 420743.66 | 354781.6 | 410971.62 | 0 |
| APIP | Q96GX9-3 | 0 | 0 | 335282.25 | 0 | 0 |
| APMAP | Q9HDC9 | 0 | 481518.49 | 218689.6 | 357817.03 | 0 |
| APMAP | Q9HDC9-2 | 0 | 0 | 0 | 0 | 0 |
| APOA1 | P02647 | 0 | 222531.66 | 2401066.796 | 371813.538 | 0 |
| APOA2 | P02652 | 0 | 0 | 38699.594 | 0 | 0 |
| APOA4 | P06727 | 0 | 0 | 0 | 0 | 0 |
| APOB | P04114 | 0 | 202533.025 | 737175.163 | 331282.047 | 0 |
| APOBEC2 | Q9Y235 | 32341.023 | 0 | 0 | 0 | 0 |
| APOBEC3A | P31941-2 | 0 | 0 | 0 | 0 | 0 |
| APOBEC3B | Q9UH17 | 0 | 0 | 0 | 0 | 0 |
| APOC2 | P02655 | 0 | 0 | 0 | 0 | 0 |
| APOC3 | P02656 | 0 | 0 | 0 | 0 | 0 |
| APOD | P05090 | 0 | 0 | 0 | 0 | 0 |
| APOE | P02649 | 0 | 0 | 0 | 0 | 0 |
| APOH | P02749 | 0 | 0 | 0 | 0 | 0 |
| APOL1 | O14791-2 | 0 | 0 | 0 | 0 | 0 |
| APOL4 | Q9BPW4-2 | 0 | 0 | 0 | 0 | 0 |
| APOM | O95445 | 0 | 0 | 0 | 0 | 0 |
| APOO | Q9BUR5 | 0 | 0 | 0 | 0 | 0 |

| Gene | ID | s1_11 | s1_12 | s1_13 | s1_14 | s1_15 |
|---|---|---|---|---|---|---|
| APOO | Q9BUR5-2 | 0 | 0 | 16185.547 | 0 | 0 |
| APOOL | Q6UXV4 | 0 | 22639.39 | 45106.33 | 0 | 0 |
| APP | P05067-10 | 0 | 0 | 0 | 0 | 0 |
| APPL1 | Q9UKG1 | 0 | 88422.49 | 148620.7 | 75461.04 | 0 |
| APPL2 | Q8NEU8-3 | 0 | 88573.69 | 0 | 162282.42 | 0 |
| APRT | P07741 | 0 | 421832.66 | 453927.116 | 277313.75 | 0 |
| AQP1 | P29972 | 0 | 0 | 0 | 0 | 0 |
| AQP1 | P29972-2 | 0 | 0 | 0 | 0 | 0 |
| AQP4 | P55087-2 | 0 | 0 | 0 | 0 | 0 |
| AQR | O60306 | 0 | 139264.36 | 12366.461 | 132812.56 | 0 |
| ARAF | P10398 | 0 | 0 | 0 | 0 | 0 |
| ARAP1 | Q96P48-1 | 0 | 0 | 0 | 72935.11 | 0 |
| ARCN1 | P48444 | 672909.436 | 481985.815 | 1517077.765 | 701330.508 | 0 |
| ARF3 | P61204 | 1094518.6 | 1493047.9 | 1319101.34 | 2034304.525 | 0 |
| ARF4 | P18085 | 1278500.6 | 2301875 | 1810275.57 | 2684262.28 | 0 |
| ARF5 | P84085 | 1112981 | 1868750.6 | 1415996.2 | 1975233.2 | 0 |
| ARF6 | P62330 | 0 | 191858.95 | 0 | 202809.14 | 0 |
| ARFGAP1 | Q8N6T3-3 | 0 | 0 | 0 | 0 | 0 |
| ARFGAP1 | Q8N6T3-2 | 0 | 0 | 0 | 0 | 0 |
| ARFGAP2 | Q8N6H7 | 0 | 137146.812 | 0 | 0 | 0 |
| ARFGAP3 | Q9NP61-2 | 0 | 29613.348 | 35145.906 | 67883.625 | 0 |
| ARFGEF1 | Q9Y6D6 | 0 | 0 | 0 | 0 | 0 |
| ARFGEF2 | Q9Y6D5 | 0 | 0 | 0 | 0 | 0 |
| ARFIP1 | P53367-2 | 0 | 0 | 0 | 0 | 0 |
| ARFIP2 | P53365-2 | 0 | 0 | 0 | 0 | 0 |
| ARFRP1 | Q13795-2 | 0 | 0 | 0 | 0 | 0 |
| ARG1 | P05089-2 | 207656.73 | 0 | 0 | 0 | 0 |
| ARHGAP1 | Q07960 | 172713.53 | 428412.896 | 483939.114 | 671823.264 | 0 |
| ARHGAP17 | Q68EM7 | 414871.56 | 209693.88 | 228047.55 | 231683.77 | 0 |
| ARHGAP17 | Q68EM7-2 | 0 | 42144.484 | 41994.71 | 0 | 0 |
| ARHGAP18 | Q8N392-2 | 0 | 0 | 0 | 0 | 0 |
| ARHGAP24 | Q8N264-2 | 0 | 0 | 0 | 0 | 0 |
| ARHGAP28 | Q9P2N2 | 0 | 138896.8 | 0 | 80074.7 | 0 |
| ARHGAP35 | Q9NRY4 | 0 | 374968.102 | 39406.344 | 307369.47 | 0 |
| ARHGDIA | P52565 | 2662943.44 | 847659.7 | 2137475.32 | 1344232.37 | 0 |
| ARHGDIB | P52566 | 0 | 120329.375 | 0 | 0 | 0 |
| ARHGEF1 | Q92888-3 | 0 | 0 | 0 | 0 | 0 |
| ARHGEF1 | Q92888-2 | 0 | 0 | 0 | 0 | 0 |
| ARHGEF10 | O15013-4 | 0 | 0 | 0 | 0 | 0 |
| ARHGEF11 | O15085-2 | 0 | 0 | 0 | 0 | 0 |
| ARHGEF12 | Q9NZN5-2 | 0 | 0 | 0 | 62722.66 | 0 |
| ARHGEF18 | Q6ZSZ5-1 | 0 | 0 | 0 | 0 | 0 |
| ARHGEF2 | Q92974-2 | 0 | 117015.316 | 205585.777 | 153178.66 | 0 |

| Gene | ID | s1_11 | s1_12 | s1_13 | s1_14 | s1_15 |
| --- | --- | --- | --- | --- | --- | --- |
| ARHGEF40 | Q8TER5-3 | 0 | 0 | 0 | 0 | 0 |
| ARHGEF6 | Q15052 | 0 | 0 | 0 | 0 | 0 |
| ARHGEF6 | Q15052-2 | 0 | 0 | 0 | 0 | 0 |
| ARHGEF7 | Q14155-1 | 38604.664 | 187568.445 | 231834.796 | 165537.58 | 0 |
| ARHGEF7 | Q14155-3 | 34536.586 | 39688.008 | 40570.633 | 0 | 0 |
| ARID1A | O14497-2 | 0 | 177789.73 | 178112.34 | 177503.11 | 0 |
| ARID1A | O14497 | 77049.93 | 122195.629 | 18383.809 | 0 | 0 |
| ARID1B | Q8NFD5-2 | 0 | 127174.875 | 0 | 139378.27 | 0 |
| ARID3A | Q99856 | 0 | 0 | 0 | 0 | 0 |
| ARID3B | Q8IVW6-3 | 0 | 0 | 0 | 0 | 0 |
| ARIH1 | Q9Y4X5 | 0 | 0 | 0 | 0 | 0 |
| ARL1 | P40616-2 | 0 | 302197.47 | 0 | 222795.84 | 0 |
| ARL1 | P40616 | 0 | 0 | 0 | 0 | 0 |
| ARL14EP | Q8N8R7 | 0 | 0 | 0 | 0 | 0 |
| ARL2 | P36404 | 0 | 114929.43 | 0 | 0 | 0 |
| ARL2 | P36404-2 | 0 | 0 | 0 | 0 | 0 |
| ARL2BP | Q9Y2Y0-2 | 0 | 100330.914 | 0 | 0 | 0 |
| ARL3 | P36405 | 753225.5 | 507554.7 | 750689.6 | 726288.4 | 0 |
| ARL6IP4 | Q66PJ3 | 0 | 0 | 0 | 0 | 0 |
| ARL6IP5 | O75915 | 53740.098 | 225386.55 | 294757.12 | 362627.863 | 0 |
| ARL6IP6 | Q8N6S5 | 0 | 0 | 0 | 0 | 0 |
| ARL8A | Q96BM9 | 0 | 167805.83 | 0 | 153253.95 | 0 |
| ARL8B | Q9NVJ2 | 0 | 171516.7 | 0 | 151733 | 0 |
| ARMC1 | Q9NVT9 | 0 | 121909.16 | 0 | 92420.23 | 0 |
| ARMC10 | Q8N2F6-2 | 0 | 0 | 0 | 0 | 0 |
| ARMC6 | Q6NXE6-2 | 0 | 89419.055 | 0 | 0 | 0 |
| ARMC8 | Q8IUR7-2 | 0 | 0 | 0 | 0 | 0 |
| ARMCX1 | Q9P291 | 0 | 0 | 0 | 0 | 0 |
| ARMCX2 | Q7L311 | 0 | 0 | 57308.825 | 0 | 0 |
| ARMCX3 | Q9UH62 | 0 | 0 | 0 | 0 | 0 |
| ARMT1 | Q9H993 | 0 | 258136.72 | 0 | 237359.45 | 0 |
| ARPC1A | Q92747 | 60769.184 | 190285.19 | 0 | 185319.518 | 0 |
| ARPC1B | O15143 | 0 | 0 | 0 | 0 | 0 |
| ARPC2 | O15144 | 0 | 189144.363 | 293424.725 | 153723.45 | 0 |
| ARPC3 | O15145 | 0 | 233453.11 | 0 | 335234.5 | 0 |
| ARPC4 | P59998-3 | 280254.44 | 751179.797 | 531883.51 | 620252.4 | 0 |
| ARPC5 | O15511 | 0 | 73972.81 | 0 | 108134.32 | 0 |
| ARPC5 | O15511-2 | 0 | 0 | 0 | 0 | 0 |
| ARPC5L | Q9BPX5 | 0 | 160333.73 | 0 | 128968.87 | 0 |
| ARPIN | Q7Z6K5-2 | 0 | 0 | 0 | 0 | 0 |
| ARRB1 | P49407-2 | 0 | 65978.25 | 0 | 60821.867 | 0 |
| ARSA | P15289-2 | 0 | 0 | 0 | 0 | 0 |
| ARSB | P15848 | 0 | 0 | 0 | 0 | 0 |

| Gene | ID | s1_11 | s1_12 | s1_13 | s1_14 | s1_15 |
|---|---|---|---|---|---|---|
| ARSK | Q6UWY0 | 0 | 0 | 0 | 0 | 0 |
| ART3 | Q13508 | 0 | 0 | 0 | 0 | 0 |
| ART3 | Q13508-2 | 0 | 0 | 0 | 0 | 0 |
| ARVCF | O00192-2 | 0 | 0 | 0 | 0 | 0 |
| ARX | Q96QS3 | 0 | 0 | 0 | 0 | 0 |
| AS3MT | Q9HBK9-2 | 0 | 118129.96 | 0 | 0 | 0 |
| ASAH1 | Q13510-2 | 0 | 100668.305 | 289616.66 | 131380.19 | 0 |
| ASAP1 | Q9ULH1-2 | 0 | 0 | 0 | 0 | 0 |
| ASAP2 | O43150-2 | 0 | 0 | 0 | 0 | 0 |
| ASAP3 | Q8TDY4-3 | 0 | 0 | 0 | 0 | 0 |
| ASB5 | Q8WWX0-2 | 0 | 0 | 0 | 0 | 0 |
| ASB9 | Q96DX5-2 | 0 | 0 | 0 | 0 | 0 |
| ASCC3 | Q8N3C0 | 0 | 0 | 0 | 0 | 0 |
| ASF1A | Q9Y294 | 0 | 120736.63 | 0 | 100967.625 | 0 |
| ASH2L | Q9UBL3 | 0 | 90104.67 | 0 | 131233.3 | 0 |
| ASH2L | Q9UBL3-2 | 0 | 0 | 0 | 0 | 0 |
| ASMTL | O95671 | 0 | 230630.4 | 0 | 337457.94 | 0 |
| ASMTL | O95671-2 | 0 | 0 | 0 | 0 | 0 |
| ASNS | P08243-2 | 0 | 29919.88 | 0 | 0 | 0 |
| ASPA | P45381 | 0 | 0 | 0 | 0 | 0 |
| ASPH | Q12797-10 | 276485.25 | 430507.85 | 630957.036 | 580367.566 | 0 |
| ASPH | Q12797-3 | 0 | 0 | 0 | 0 | 0 |
| ASPN | Q9BXN1 | 0 | 40913.375 | 86248.406 | 97288.45 | 0 |
| ASPRV1 | Q53RT3 | 0 | 0 | 0 | 0 | 0 |
| ASPSCR1 | Q9BZE9-2 | 0 | 0 | 0 | 53834.832 | 0 |
| ASS1 | P00966 | 0 | 0 | 0 | 0 | 0 |
| ATAD1 | Q8NBU5 | 0 | 18730.799 | 0 | 0 | 0 |
| ATAD3A | Q9NVI7-2 | 64435.402 | 62464.293 | 72175.914 | 84600.195 | 0 |
| ATAD3B | Q5T9A4 | 0 | 66553.52 | 61131.18 | 52656.008 | 0 |
| ATF2 | P15336-2 | 0 | 0 | 0 | 0 | 0 |
| ATF7 | P17544-2 | 0 | 0 | 0 | 0 | 0 |
| ATF7IP | Q6VMQ6-2 | 0 | 0 | 0 | 0 | 0 |
| ATG16L1 | Q676U5-2 | 0 | 0 | 0 | 0 | 0 |
| ATG3 | Q9NT62 | 184664.03 | 0 | 0 | 0 | 0 |
| ATG4A | Q8WYN0-2 | 0 | 0 | 0 | 0 | 0 |
| ATG4B | Q9Y4P1-2 | 0 | 135784.55 | 264406.7 | 126569.4 | 0 |
| ATG5 | Q9H1Y0 | 0 | 0 | 0 | 0 | 0 |
| ATG7 | O95352 | 0 | 121047.28 | 0 | 141928.34 | 0 |
| ATG7 | O95352-2 | 0 | 0 | 0 | 0 | 0 |
| ATG9A | Q7Z3C6 | 0 | 0 | 0 | 0 | 0 |
| ATIC | P31939 | 649943.09 | 710912.06 | 526506.81 | 615460.45 | 0 |
| ATIC | P31939-2 | 0 | 0 | 21147.396 | 36928.523 | 0 |
| ATL2 | Q8NHH9-2 | 0 | 42864.273 | 0 | 44777.5 | 0 |

| Gene | ID | s1_11 | s1_12 | s1_13 | s1_14 | s1_15 |
|---|---|---|---|---|---|---|
| ATL3 | Q6DD88 | 0 | 108464.69 | 261133.07 | 145350.42 | 0 |
| ATM | Q13315 | 0 | 0 | 0 | 0 | 0 |
| ATOX1 | O00244 | 0 | 0 | 0 | 0 | 0 |
| ATP11C | Q8NB49-2 | 0 | 0 | 0 | 0 | 0 |
| ATP12A | P54707-2 | 0 | 0 | 0 | 0 | 0 |
| ATP13A1 | Q9HD20 | 0 | 0 | 36540.926 | 24852.13 | 0 |
| ATP1A1 | P05023-3 | 258027.58 | 97242.83 | 329578.86 | 153061.325 | 0 |
| ATP1A2 | P50993 | 307774.456 | 98070.1 | 384651.91 | 117923.95 | 0 |
| ATP1A4 | Q13733 | 0 | 94344.64 | 107252.7 | 84117.71 | 0 |
| ATP1B1 | P05026-2 | 45129.324 | 152384.27 | 0 | 97699.055 | 0 |
| ATP1B3 | P54709 | 0 | 0 | 324134.306 | 0 | 0 |
| ATP1B4 | Q9UN42-2 | 0 | 0 | 0 | 0 | 0 |
| ATP2A1 | O14983-2 | 476867.16 | 155255.97 | 1248040.5 | 261154.11 | 916797.115 |
| ATP2A1 | O14983 | 1255368.5 | 269432 | 425394.94 | 182519.78 | 229879.9 |
| ATP2A2 | P16615-2 | 821899.46 | 500461.494 | 1073994.56 | 592091.629 | 852686.66 |
| ATP2A2 | P16615-3 | 389890.12 | 150438.62 | 230511.66 | 123121.93 | 153512.86 |
| ATP2A3 | Q93084-2 | 963811.44 | 149237.57 | 1408062.4 | 157871.885 | 0 |
| ATP2B1 | P20020-1 | 0 | 175433.66 | 491652.114 | 256120.74 | 0 |
| ATP2B4 | P23634-6 | 0 | 177930.9 | 325247.66 | 264513.12 | 0 |
| ATP2B4 | P23634-2 | 0 | 0 | 65173.824 | 37367.59 | 0 |
| ATP2C1 | P98194-2 | 0 | 0 | 52806.24 | 0 | 0 |
| ATP4A | P20648 | 0 | 0 | 0 | 0 | 0 |
| ATP5F1A | P25705 | 3429875.3 | 2794881.216 | 3737542.415 | 3287926.9 | 1040050.18 |
| ATP5F1B | P06576 | 5784173.33 | 2934292.554 | 6162132.895 | 3690869.67 | 2164706.8 |
| ATP5F1C | P36542 | 0 | 250751.61 | 630081.44 | 259580.88 | 0 |
| ATP5F1C | P36542-2 | 0 | 62399.453 | 127971.35 | 95742.97 | 0 |
| ATP5F1D | P30049 | 0 | 0 | 0 | 0 | 0 |
| ATP5F1E | P56381 | 0 | 0 | 0 | 0 | 0 |
| ATP5MC1 | P05496 | 0 | 0 | 0 | 0 | 0 |
| ATP5MD | Q96IX5 | 0 | 0 | 82509.28 | 0 | 0 |
| ATP5ME | P56385 | 0 | 0 | 0 | 0 | 0 |
| ATP5MF | P56134-2 | 0 | 0 | 0 | 96561.875 | 0 |
| ATP5MF | P56134-3 | 0 | 0 | 133820.53 | 37744.59 | 0 |
| ATP5MG | O75964 | 0 | 0 | 52862.066 | 0 | 0 |
| ATP5MPL | P56378 | 0 | 0 | 0 | 0 | 0 |
| ATP5PB | P24539 | 203910.302 | 170875.66 | 178793.86 | 180604.833 | 0 |
| ATP5PD | O75947 | 1002764.805 | 420243.845 | 867682.997 | 856196.046 | 0 |
| ATP5PF | P18859-2 | 0 | 0 | 84958.957 | 71005.06 | 0 |
| ATP5PO | P48047 | 713974.2 | 354773.735 | 715957.86 | 566604.38 | 0 |
| ATP6AP1 | Q15904 | 0 | 0 | 0 | 0 | 0 |
| ATP6AP2 | O75787-2 | 0 | 0 | 0 | 0 | 0 |
| ATP6V0A1 | Q93050-1 | 0 | 0 | 10988.347 | 0 | 0 |
| ATP6V0A2 | Q9Y487 | 0 | 0 | 0 | 0 | 0 |

| Gene | ID | s1_11 | s1_12 | s1_13 | s1_14 | s1_15 |
|---|---|---|---|---|---|---|
| ATP6V0C | P27449 | 0 | 0 | 0 | 0 | 0 |
| ATP6V0D1 | P61421 | 0 | 171780.72 | 0 | 123486.33 | 0 |
| ATP6V1A | P38606 | 351262.4 | 206310.88 | 389341.4 | 232618.23 | 0 |
| ATP6V1A | P38606-2 | 0 | 46728.277 | 52923.016 | 37738.73 | 0 |
| ATP6V1B1 | P15313 | 0 | 0 | 0 | 0 | 0 |
| ATP6V1B2 | P21281 | 0 | 241877.376 | 241475.13 | 292853.11 | 0 |
| ATP6V1C1 | P21283 | 0 | 0 | 0 | 0 | 0 |
| ATP6V1D | Q9Y5K8 | 0 | 0 | 0 | 0 | 0 |
| ATP6V1E1 | P36543 | 162906.61 | 134895.31 | 215851.45 | 0 | 0 |
| ATP6V1E1 | P36543-2 | 0 | 0 | 0 | 0 | 0 |
| ATP6V1F | Q16864-2 | 0 | 0 | 0 | 0 | 0 |
| ATP6V1G1 | O75348 | 0 | 0 | 0 | 0 | 0 |
| ATP6V1H | Q9UI12-2 | 0 | 169465.66 | 0 | 113650.016 | 0 |
| ATP9A | O75110 | 0 | 0 | 0 | 0 | 0 |
| ATPAF1 | Q5TC12-2 | 0 | 0 | 0 | 0 | 0 |
| ATPAF2 | Q8N5M1 | 0 | 67224.86 | 0 | 39449.07 | 0 |
| ATR | Q13535-2 | 0 | 0 | 0 | 0 | 0 |
| ATRX | P46100-3 | 0 | 69809.82 | 90244.76 | 79709.22 | 0 |
| ATRX | P46100-2 | 0 | 0 | 0 | 0 | 0 |
| ATXN10 | Q9UBB4 | 0 | 149850.92 | 184594.53 | 137616.08 | 0 |
| ATXN10 | Q9UBB4-2 | 0 | 0 | 0 | 0 | 0 |
| ATXN2 | Q99700-2 | 0 | 91138.723 | 0 | 0 | 0 |
| ATXN2L | Q8WWM7-2 | 0 | 0 | 0 | 37311.52 | 0 |
| ATXN7 | O15265-2 | 0 | 0 | 0 | 0 | 0 |
| ATXN7L3B | Q96GX2 | 0 | 0 | 0 | 0 | 0 |
| AUTS2 | Q8WXX7-2 | 0 | 0 | 0 | 0 | 0 |
| AVEN | Q9NQS1 | 0 | 0 | 0 | 0 | 0 |
| AVIL | O75366-2 | 0 | 0 | 0 | 0 | 0 |
| AZGP1 | P25311 | 0 | 0 | 0 | 0 | 0 |
| AZU1 | P20160 | 0 | 0 | 0 | 0 | 0 |
| B2M | P61769 | 0 | 0 | 0 | 0 | 0 |
| B3GALNT1 | O75752 | 0 | 0 | 0 | 0 | 0 |
| B3GALT6 | Q96L58 | 0 | 0 | 0 | 0 | 0 |
| B3GAT3 | O94766-2 | 0 | 0 | 0 | 0 | 0 |
| B3GLCT | Q6Y288 | 0 | 173854.36 | 276403.06 | 222059.16 | 0 |
| B4GALT1 | P15291-2 | 0 | 0 | 0 | 0 | 0 |
| BABAM1 | Q9NWV8 | 0 | 0 | 0 | 0 | 0 |
| BABAM1 | Q9NWV8-3 | 0 | 0 | 0 | 0 | 0 |
| BABAM2 | Q9NXR7 | 0 | 0 | 0 | 0 | 0 |
| BABAM2 | Q9NXR7-1 | 0 | 0 | 0 | 0 | 0 |
| BAG1 | Q99933-3 | 0 | 96814.8 | 0 | 0 | 0 |
| BAG2 | O95816 | 0 | 0 | 0 | 0 | 0 |
| BAG3 | O95817 | 0 | 0 | 0 | 0 | 0 |

| Gene | ID | s1_11 | s1_12 | s1_13 | s1_14 | s1_15 |
|---|---|---|---|---|---|---|
| BAG4 | O95429-2 | 0 | 0 | 0 | 0 | 0 |
| BAG5 | Q9UL15-2 | 0 | 125594.73 | 0 | 95519.914 | 0 |
| BAG6 | P46379-2 | 0 | 94530.99 | 0 | 102892.93 | 0 |
| BAK1 | Q16611 | 0 | 0 | 0 | 0 | 0 |
| BANF1 | O75531 | 3629772.34 | 1157847.82 | 1682806.53 | 2371791.34 | 0 |
| BAP18 | Q8IXM2-3 | 0 | 155010.23 | 0 | 109116.26 | 0 |
| BASP1 | P80723 | 83769.47 | 33900.43 | 31771.895 | 136504.48 | 0 |
| BAX | Q07812-2 | 0 | 98088.55 | 94023.37 | 78122.08 | 0 |
| BAZ1B | Q9UIG0-2 | 46532.46 | 217960.96 | 296361.62 | 163050.8 | 0 |
| BBS5 | Q8N3I7 | 0 | 0 | 0 | 0 | 0 |
| BCAM | P50895 | 0 | 72988.31 | 0 | 0 | 0 |
| BCAP31 | P51572-2 | 204235.492 | 292912.97 | 341654.27 | 735462.25 | 0 |
| BCAR1 | P56945-3 | 0 | 0 | 0 | 0 | 0 |
| BCAS2 | O75934 | 127251.945 | 303219.76 | 83138.125 | 197904.39 | 0 |
| BCAS3 | Q9H6U6-2 | 0 | 0 | 0 | 0 | 0 |
| BCAT1 | P54687-5 | 374119.62 | 219325.89 | 0 | 187784.64 | 0 |
| BCAT1 | P54687-2 | 0 | 0 | 0 | 0 | 0 |
| BCAT2 | O15382 | 0 | 94867.83 | 0 | 0 | 0 |
| BCCIP | Q9P287-3 | 322858.3 | 307415.72 | 0 | 313393.75 | 0 |
| BCHE | P06276 | 0 | 0 | 0 | 0 | 0 |
| BCKDHA | P12694 | 0 | 146056.1 | 0 | 0 | 0 |
| BCKDHA | P12694-2 | 0 | 0 | 0 | 0 | 0 |
| BCKDHB | P21953 | 0 | 98385.125 | 0 | 88978.48 | 0 |
| BCKDK | O14874-2 | 0 | 0 | 0 | 0 | 0 |
| BCL11A | Q9H165-6 | 0 | 0 | 0 | 0 | 0 |
| BCL11A | Q9H165 | 51702.152 | 55039.773 | 0 | 0 | 0 |
| BCL11B | Q9C0K0-2 | 0 | 0 | 0 | 0 | 0 |
| BCL2 | P10415-2 | 0 | 0 | 0 | 0 | 0 |
| BCL2L13 | Q9BXK5 | 0 | 0 | 0 | 0 | 0 |
| BCL7C | Q8WUZ0 | 0 | 0 | 0 | 0 | 0 |
| BCL9 | O00512 | 0 | 0 | 0 | 0 | 0 |
| BCL9L | Q86UU0-2 | 0 | 0 | 0 | 0 | 0 |
| BCLAF1 | Q9NYF8-2 | 0 | 69990.586 | 49776.035 | 0 | 0 |
| BCS1L | Q9Y276 | 0 | 0 | 0 | 0 | 0 |
| BDH1 | Q02338 | 0 | 0 | 0 | 0 | 0 |
| BDH2 | Q9BUT1 | 0 | 187667.45 | 156155.73 | 167110.25 | 0 |
| BEND5 | Q7L4P6-2 | 0 | 0 | 0 | 0 | 0 |
| BET1 | O15155 | 0 | 0 | 49507.633 | 33874.453 | 0 |
| BET1L | Q9NYM9 | 0 | 0 | 0 | 0 | 0 |
| BGLAP | P02818 | 0 | 0 | 0 | 0 | 0 |
| BGN | P21810 | 0 | 53734.15 | 411185.378 | 304104.46 | 0 |
| BICD2 | Q8TD16-2 | 0 | 64930.973 | 0 | 84286.24 | 0 |
| BICRA | Q9NZM4-2 | 0 | 0 | 0 | 0 | 0 |

| Gene | ID | s1_11 | s1_12 | s1_13 | s1_14 | s1_15 |
|---|---|---|---|---|---|---|
| BID | P55957 | 0 | 212653.77 | 0 | 0 | 0 |
| BIN1 | O00499-3 | 647713.06 | 762651.985 | 823233.13 | 661166.452 | 0 |
| BIN1 | O00499-10 | 0 | 0 | 0 | 0 | 0 |
| BIRC6 | Q9NR09 | 0 | 0 | 0 | 0 | 0 |
| BLMH | Q13867 | 627242 | 413156.968 | 372329.665 | 261632.64 | 0 |
| BLOC1S2 | Q6QNY1-2 | 0 | 0 | 0 | 0 | 0 |
| BLOC1S5 | Q8TDH9-2 | 0 | 0 | 0 | 0 | 0 |
| BLOC1S6 | Q9UL45 | 0 | 0 | 0 | 0 | 0 |
| BLVRA | P53004 | 0 | 115003.805 | 209857.05 | 0 | 0 |
| BLVRB | P30043 | 560027.328 | 317841.47 | 999996.103 | 534247.404 | 0 |
| BMI1 | P35226 | 0 | 0 | 0 | 0 | 0 |
| BMP2K | Q9NSY1 | 0 | 0 | 0 | 0 | 0 |
| BMS1 | Q14692 | 0 | 0 | 0 | 0 | 0 |
| BNIP1 | Q12981-1 | 0 | 0 | 0 | 0 | 0 |
| BOC | Q9BWV1-2 | 0 | 0 | 0 | 0 | 0 |
| BOD1L1 | Q8NFC6 | 0 | 92766.305 | 0 | 94098.42 | 0 |
| BOLA2 | Q9H3K6 | 0 | 0 | 0 | 0 | 0 |
| BOP1 | Q14137-2 | 0 | 105278.586 | 0 | 83561.75 | 0 |
| BPGM | P07738 | 0 | 0 | 0 | 0 | 0 |
| BPHL | Q86WA6-2 | 0 | 0 | 0 | 0 | 0 |
| BPI | P17213 | 0 | 0 | 0 | 0 | 0 |
| BPNT1 | O95861-2 | 0 | 107554.78 | 169607.64 | 133823.1 | 0 |
| BPNT2 | Q9NX62 | 0 | 104596.46 | 71261.912 | 107081.59 | 0 |
| BPTF | Q12830-2 | 0 | 145115.84 | 0 | 0 | 0 |
| BRAT1 | Q6PJG6 | 0 | 0 | 0 | 0 | 0 |
| BRCC3 | P46736-2 | 0 | 0 | 0 | 0 | 0 |
| BRD3 | Q15059 | 175124.08 | 204262.94 | 128012.47 | 195237.78 | 0 |
| BRD4 | O60885 | 0 | 163957.865 | 80863.31 | 119213.08 | 0 |
| BRD4 | O60885-2 | 0 | 0 | 0 | 0 | 0 |
| BRD7 | Q9NPI1-2 | 0 | 91805.13 | 0 | 0 | 0 |
| BRD9 | Q9H8M2 | 0 | 0 | 0 | 0 | 0 |
| BRF1 | Q92994-3 | 0 | 0 | 0 | 0 | 0 |
| BRF1 | Q92994-2 | 0 | 0 | 0 | 0 | 0 |
| BRI3BP | Q8WY22 | 0 | 0 | 0 | 0 | 0 |
| BRIX1 | Q8TDN6 | 35177.62 | 82439.46 | 41430.97 | 31811.89 | 0 |
| BRMS1 | Q9HCU9 | 0 | 0 | 0 | 0 | 0 |
| BRMS1L | Q5PSV4-2 | 0 | 0 | 0 | 0 | 0 |
| BROX | Q5VW32-2 | 0 | 76118.64 | 0 | 0 | 0 |
| BSCL2 | Q96G97 | 0 | 0 | 0 | 0 | 0 |
| BSG | P35613-2 | 0 | 51506.453 | 0 | 65592.484 | 0 |
| BSN | Q9UPA5 | 0 | 0 | 0 | 0 | 0 |
| BST2 | Q10589-2 | 0 | 0 | 0 | 0 | 0 |
| BTAF1 | O14981 | 0 | 0 | 0 | 0 | 0 |

| Gene | ID | s1_11 | s1_12 | s1_13 | s1_14 | s1_15 |
|---|---|---|---|---|---|---|
| BTD | P43251-2 | 0 | 0 | 0 | 0 | 0 |
| BTF3 | P20290-2 | 832181.23 | 380055.436 | 908805.89 | 570262.33 | 0 |
| BTF3L4 | Q96K17 | 654988.6 | 360452.92 | 429435.2 | 323512.38 | 0 |
| BUB3 | O43684-2 | 73974.77 | 245112.145 | 91053.43 | 29019.863 | 0 |
| BUD23 | O43709-3 | 0 | 0 | 0 | 0 | 0 |
| BUD31 | P41223-2 | 0 | 0 | 0 | 185197.88 | 0 |
| BYSL | Q13895 | 0 | 0 | 0 | 0 | 0 |
| BZW1 | Q7L1Q6-3 | 0 | 140323.97 | 0 | 111665.234 | 0 |
| BZW2 | Q9Y6E2 | 0 | 349580.84 | 0 | 302283.3 | 0 |
| C11orf54 | Q9H0W9-2 | 0 | 95555.4 | 249127.17 | 0 | 0 |
| C11orf68 | Q9H3H3 | 0 | 0 | 0 | 0 | 0 |
| C11orf95 | C9JLR9 | 0 | 0 | 0 | 0 | 0 |
| C12orf57 | Q99622 | 0 | 138886.55 | 0 | 106806.28 | 0 |
| C17orf75 | Q9HAS0 | 0 | 0 | 0 | 0 | 0 |
| C19orf25 | Q9UFG5-2 | 0 | 65228.383 | 62406.496 | 0 | 0 |
| C1orf174 | Q8IYL3 | 0 | 0 | 0 | 0 | 0 |
| C1QA | P02745 | 0 | 0 | 0 | 0 | 0 |
| C1QB | P02746 | 0 | 0 | 0 | 48437.637 | 0 |
| C1QBP | Q07021 | 2378481.17 | 1006849.706 | 1545056.205 | 1314308.36 | 0 |
| C1QC | P02747 | 0 | 0 | 0 | 0 | 0 |
| C1QTNF3 | Q9BXJ4-2 | 0 | 0 | 0 | 0 | 0 |
| C1R | P00736 | 0 | 0 | 0 | 0 | 0 |
| C1S | P09871 | 0 | 0 | 0 | 0 | 0 |
| C2 | P06681-3 | 0 | 0 | 0 | 0 | 0 |
| C20orf27 | Q9GZN8-2 | 0 | 0 | 0 | 0 | 0 |
| C2CD5 | Q86YS7-3 | 0 | 125705.22 | 0 | 0 | 0 |
| C2orf49 | Q9BVC5-2 | 0 | 0 | 0 | 0 | 0 |
| C3 | P01024 | 0 | 0 | 0 | 0 | 0 |
| C3orf38 | Q5JPI3-2 | 0 | 0 | 0 | 0 | 0 |
| C4A | P0C0L4 | 0 | 0 | 0 | 0 | 0 |
| C4A | P0C0L4-2 | 0 | 0 | 0 | 0 | 0 |
| C4B | P0C0L5 | 0 | 0 | 0 | 0 | 0 |
| C4BPA | P04003 | 0 | 0 | 0 | 0 | 0 |
| C4BPB | P20851-2 | 0 | 0 | 0 | 0 | 0 |
| C4orf46 | Q504U0 | 0 | 0 | 0 | 0 | 0 |
| C4orf54 | D6RIA3 | 0 | 0 | 0 | 0 | 0 |
| C5 | P01031 | 0 | 0 | 0 | 0 | 0 |
| C5orf24 | Q7Z6I8 | 0 | 0 | 0 | 0 | 0 |
| C5orf24 | Q7Z6I8-2 | 0 | 0 | 0 | 0 | 0 |
| C5orf51 | A6NDU8 | 0 | 0 | 0 | 0 | 0 |
| C6 | P13671 | 0 | 0 | 0 | 0 | 0 |
| C6orf120 | Q7Z4R8 | 0 | 0 | 0 | 0 | 0 |
| C6orf136 | Q5SQH8-2 | 0 | 0 | 0 | 0 | 0 |

| Gene | ID | s1_11 | s1_12 | s1_13 | s1_14 | s1_15 |
|---|---|---|---|---|---|---|
| C7 | P10643 | 0 | 0 | 0 | 0 | 0 |
| C7orf26 | Q96N11-2 | 0 | 0 | 0 | 0 | 0 |
| C7orf50 | Q9BRJ6 | 0 | 0 | 0 | 0 | 0 |
| C8A | P07357 | 0 | 0 | 0 | 0 | 0 |
| C8B | P07358 | 0 | 0 | 0 | 0 | 0 |
| C8orf33 | Q9H7E9-2 | 0 | 0 | 0 | 0 | 0 |
| C8orf82 | Q6P1X6 | 0 | 111083.44 | 0 | 117727.81 | 0 |
| C9 | P02748 | 0 | 0 | 0 | 0 | 0 |
| C9orf64 | Q5T6V5 | 55874.75 | 204677.36 | 0 | 339904.7 | 0 |
| C9orf78 | Q9NZ63 | 0 | 0 | 0 | 0 | 0 |
| CA1 | P00915 | 0 | 0 | 281476.7 | 133280.69 | 0 |
| CA2 | P00918 | 735197.06 | 216640.36 | 0 | 364422.135 | 0 |
| CA3 | P07451 | 1559725.96 | 287674.26 | 1830596.6 | 930467.49 | 1559548.6 |
| CAAP1 | Q9H8G2 | 0 | 0 | 0 | 0 | 0 |
| CAB39 | Q9Y376 | 0 | 110188.73 | 205152.17 | 99339.07 | 0 |
| CAB39L | Q9H9S4 | 0 | 0 | 0 | 0 | 0 |
| CACNA1I | Q9P0X4-2 | 0 | 0 | 0 | 0 | 0 |
| CACNA1S | Q13698 | 46573.867 | 0 | 0 | 0 | 0 |
| CACNA2D1 | P54289-5 | 0 | 0 | 0 | 0 | 0 |
| CACNA2D1 | P54289-2 | 0 | 0 | 0 | 0 | 0 |
| CACNA2D1 | P54289 | 39928.918 | 0 | 11101.712 | 0 | 0 |
| CACNA2D2 | Q9NY47-2 | 0 | 0 | 0 | 0 | 0 |
| CACNB1 | Q02641-2 | 0 | 0 | 0 | 0 | 0 |
| CACNG1 | Q06432 | 0 | 0 | 0 | 0 | 0 |
| CACTIN | Q8WUQ7-2 | 0 | 0 | 0 | 0 | 0 |
| CACYBP | Q9HB71 | 1049417.15 | 383183.2 | 602842.666 | 382596.24 | 0 |
| CACYBP | Q9HB71-3 | 0 | 0 | 0 | 0 | 0 |
| CAD | P27708 | 152251.2 | 190891.806 | 482023.165 | 230713.604 | 0 |
| CADM1 | Q9BY67-3 | 0 | 303514.84 | 0 | 231480.7 | 0 |
| CADM1 | Q9BY67-2 | 0 | 0 | 37396.277 | 0 | 0 |
| CADM4 | Q8NFZ8 | 0 | 58463.58 | 0 | 0 | 0 |
| CALCRL | Q16602 | 0 | 0 | 0 | 0 | 0 |
| CALD1 | Q05682 | 657907.25 | 168386.02 | 716000.2 | 303562.03 | 0 |
| CALD1 | Q05682-5 | 657907.25 | 168386.02 | 716000.2 | 303562.03 | 0 |
| CALD1 | Q05682-4 | 58264.867 | 41469.11 | 59716.902 | 70870 | 0 |
| CALD1 | Q05682-2 | 0 | 39066.56 | 34438.227 | 0 | 0 |
| CALM1 | P0DP23 | 5933755.17 | 2924166.756 | 7836692.65 | 2720399.1 | 0 |
| CALML3 | P27482 | 0 | 0 | 0 | 0 | 0 |
| CALML5 | Q9NZT1 | 384863.876 | 42460.617 | 0 | 0 | 362114.584 |
| CALR | P27797 | 6374017.19 | 2773409.257 | 6854554.586 | 4794519.5 | 0 |
| CALU | O43852-2 | 619961.06 | 524597.2 | 711382.9 | 930897.44 | 0 |
| CALU | O43852-3 | 619973.2 | 577768.36 | 795295.03 | 930904.5 | 0 |
| CAMK1D | Q8IU85 | 0 | 0 | 0 | 0 | 0 |

| Gene | ID | s1_11 | s1_12 | s1_13 | s1_14 | s1_15 |
|---|---|---|---|---|---|---|
| CAMK2A | Q9UQM7 | 0 | 0 | 274162.7 | 0 | 0 |
| CAMK2A | Q9UQM7-2 | 42000.594 | 0 | 61622.055 | 45500.93 | 0 |
| CAMK2B | Q13554-2 | 0 | 0 | 359527.13 | 0 | 0 |
| CAMK2B | Q13554 | 0 | 0 | 0 | 45248.664 | 0 |
| CAMK2D | Q13557-10 | 191152.22 | 214753.6 | 266123.9 | 506761.44 | 0 |
| CAMK2D | Q13557-3 | 247257.22 | 304216.67 | 381698.06 | 580502.565 | 0 |
| CAMK2D | Q13557-11 | 56105 | 89463.07 | 171260.1 | 134166.219 | 0 |
| CAMK2G | Q13555-10 | 0 | 75641.12 | 361221.26 | 99023.7 | 0 |
| CAMK2G | Q13555-11 | 0 | 38936.33 | 45142.902 | 53058.293 | 0 |
| CAMK4 | Q16566 | 0 | 0 | 0 | 0 | 0 |
| CAMKK2 | Q96RR4-2 | 0 | 0 | 0 | 0 | 0 |
| CAMLG | P49069 | 0 | 0 | 0 | 0 | 0 |
| CAMP | P49913 | 0 | 0 | 0 | 0 | 0 |
| CAND1 | Q86VP6 | 847275.9 | 890935.94 | 1298365.55 | 865308.1 | 0 |
| CAND1 | Q86VP6-2 | 0 | 0 | 0 | 0 | 0 |
| CAND2 | O75155 | 41682.285 | 0 | 14407.175 | 0 | 0 |
| CANT1 | Q8WVQ1-3 | 0 | 0 | 0 | 0 | 0 |
| CANX | P27824-2 | 1186407.6 | 1001225.47 | 2276489.18 | 1802991.24 | 0 |
| CAP1 | Q01518 | 796750.337 | 548334.175 | 599526.652 | 693398.645 | 0 |
| CAP2 | P40123 | 0 | 132425.84 | 483868.27 | 186516.416 | 0 |
| CAP2 | P40123-2 | 0 | 0 | 0 | 0 | 0 |
| CAPG | P40121 | 237483.6 | 296286.28 | 507750.06 | 295432.226 | 0 |
| CAPN1 | P07384 | 0 | 143468.08 | 509314.773 | 280779.56 | 0 |
| CAPN2 | P17655 | 0 | 279476.5 | 223413.023 | 287652.314 | 0 |
| CAPN2 | P17655-2 | 0 | 0 | 0 | 0 | 0 |
| CAPN3 | P20807 | 0 | 0 | 0 | 0 | 0 |
| CAPN3 | P20807-2 | 0 | 0 | 0 | 0 | 0 |
| CAPN5 | O15484 | 0 | 0 | 0 | 0 | 0 |
| CAPN6 | Q9Y6Q1 | 0 | 0 | 0 | 0 | 0 |
| CAPNS1 | P04632 | 0 | 574002.7 | 431946.755 | 483406.34 | 0 |
| CAPNS2 | Q96L46 | 0 | 0 | 0 | 0 | 0 |
| CAPRIN1 | Q14444-2 | 126937.25 | 394765.485 | 93383.832 | 319044.5 | 0 |
| CAPZA1 | P52907 | 1206218.59 | 981721.203 | 2026718.17 | 1433438.13 | 0 |
| CAPZA2 | P47755 | 1307775.145 | 374996.116 | 1374613.973 | 582255.33 | 0 |
| CAPZB | P47756 | 0 | 115594.627 | 298953 | 182573.414 | 0 |
| CAPZB | P47756-2 | 0 | 102721.35 | 298953 | 135250.73 | 0 |
| CARD19 | Q96LW7-2 | 0 | 0 | 0 | 0 | 0 |
| CARHSP1 | Q9Y2V2 | 1794278.9 | 159110.11 | 1083704.8 | 253647.02 | 0 |
| CARM1 | Q86X55-1 | 40495.117 | 438817.455 | 870304.44 | 421223.26 | 0 |
| CARNS1 | A5YM72-3 | 0 | 0 | 0 | 0 | 0 |
| CARS1 | P49589-2 | 0 | 73180.16 | 0 | 69034.23 | 0 |
| CASD1 | Q96PB1 | 0 | 0 | 0 | 0 | 0 |
| CASK | O14936-3 | 0 | 127429.91 | 128467.1 | 108904.766 | 0 |

| Gene | ID | s1_11 | s1_12 | s1_13 | s1_14 | s1_15 |
|---|---|---|---|---|---|---|
| CASK | O14936-2 | 0 | 0 | 0 | 0 | 0 |
| CASP1 | P29466-2 | 0 | 0 | 0 | 0 | 0 |
| CASP14 | P31944 | 195553.48 | 0 | 0 | 0 | 0 |
| CASP3 | P42574 | 0 | 176970.95 | 0 | 174973.14 | 0 |
| CASP6 | P55212 | 0 | 116812.23 | 0 | 92992.97 | 0 |
| CASP7 | P55210-3 | 0 | 0 | 0 | 0 | 0 |
| CASQ1 | P31415 | 688520.502 | 0 | 0 | 0 | 1076833.9 |
| CASQ2 | O14958 | 0 | 134677.94 | 0 | 203732.47 | 0 |
| CAST | P20810-2 | 117602.305 | 89860.28 | 0 | 87627.81 | 0 |
| CAST | P20810-6 | 117436.78 | 89733.805 | 0 | 87504.48 | 0 |
| CAST | P20810-10 | 0 | 0 | 0 | 0 | 0 |
| CASTOR2 | A6NHX0 | 0 | 0 | 0 | 0 | 0 |
| CAT | P04040 | 669772.1 | 211155.22 | 397610.03 | 259985.53 | 0 |
| CATSPERE | Q5SY80-2 | 0 | 0 | 0 | 0 | 0 |
| CAV1 | Q03135 | 70475.4 | 0 | 40295.266 | 24862.154 | 0 |
| CAV2 | P51636-2 | 0 | 0 | 0 | 0 | 0 |
| CAV3 | P56539 | 42846.312 | 0 | 0 | 0 | 0 |
| CAVIN1 | Q6NZI2 | 0 | 60309.336 | 376313.58 | 199920.358 | 85341.74 |
| CAVIN2 | O95810 | 0 | 0 | 0 | 171851.69 | 0 |
| CAVIN3 | Q969G5 | 0 | 0 | 0 | 0 | 0 |
| CAVIN4 | Q5BKX8 | 0 | 0 | 0 | 0 | 0 |
| CBFB | Q13951-2 | 0 | 0 | 0 | 0 | 0 |
| CBLL1 | Q75N03-2 | 0 | 0 | 0 | 0 | 0 |
| CBR1 | P16152 | 386069.03 | 261106.475 | 606985.846 | 337167.297 | 0 |
| CBR3 | O75828 | 0 | 0 | 0 | 0 | 0 |
| CBR4 | Q8N4T8 | 0 | 0 | 0 | 0 | 0 |
| CBSL | P0DN79 | 0 | 102464.625 | 0 | 0 | 0 |
| CBWD6 | Q4V339 | 0 | 0 | 0 | 0 | 0 |
| CBX1 | P83916 | 13254419.4 | 2384888.37 | 4460971.3 | 2626667.475 | 0 |
| CBX2 | Q14781 | 0 | 0 | 0 | 0 | 0 |
| CBX3 | Q13185 | 13648556.38 | 2737036.93 | 5617016.4 | 2897348.12 | 0 |
| CBX5 | P45973 | 1606107.46 | 989818.16 | 889121.172 | 976979.56 | 0 |
| CBX8 | Q9HC52 | 0 | 0 | 0 | 0 | 0 |
| CC2D1A | Q6P1N0-2 | 0 | 0 | 0 | 0 | 0 |
| CC2D1B | Q5T0F9-2 | 0 | 0 | 0 | 0 | 0 |
| CCAR1 | Q8IX12-2 | 48251.06 | 149738.07 | 56475.418 | 107090.18 | 0 |
| CCAR2 | Q8N163 | 483040.13 | 590113.582 | 778046.63 | 640560.843 | 0 |
| CCDC102A | Q96A19 | 0 | 0 | 0 | 0 | 0 |
| CCDC115 | Q96NT0 | 0 | 0 | 0 | 0 | 0 |
| CCDC124 | Q96CT7 | 0 | 100810.47 | 0 | 130330.43 | 0 |
| CCDC127 | Q96BQ5 | 0 | 0 | 0 | 0 | 0 |
| CCDC134 | Q9H6E4 | 0 | 0 | 0 | 0 | 0 |
| CCDC141 | Q6ZP82-2 | 0 | 0 | 0 | 0 | 0 |

| Gene | ID | s1_11 | s1_12 | s1_13 | s1_14 | s1_15 |
|---|---|---|---|---|---|---|
| CCDC167 | Q9P0B6 | 0 | 0 | 0 | 0 | 0 |
| CCDC22 | O60826 | 0 | 0 | 0 | 0 | 0 |
| CCDC25 | Q86WR0 | 0 | 0 | 0 | 0 | 0 |
| CCDC32 | Q9BV29-2 | 0 | 0 | 0 | 0 | 0 |
| CCDC43 | Q96MW1-2 | 0 | 0 | 0 | 0 | 0 |
| CCDC47 | Q96A33-2 | 0 | 138530.565 | 50962.36 | 153420.1 | 0 |
| CCDC50 | Q8IVM0-2 | 0 | 0 | 0 | 0 | 0 |
| CCDC51 | Q96ER9-2 | 0 | 0 | 0 | 0 | 0 |
| CCDC6 | Q16204 | 281613.26 | 97331.933 | 225401.86 | 139246.598 | 0 |
| CCDC8 | Q9H0W5 | 0 | 0 | 0 | 0 | 0 |
| CCDC80 | Q76M96-2 | 0 | 0 | 0 | 0 | 0 |
| CCDC82 | Q8N4S0 | 0 | 0 | 0 | 0 | 0 |
| CCDC88A | Q3V6T2-2 | 0 | 0 | 0 | 0 | 0 |
| CCDC9 | Q9Y3X0 | 0 | 0 | 0 | 0 | 0 |
| CCDC90B | Q9GZT6-2 | 0 | 0 | 0 | 0 | 0 |
| CCDC97 | Q96F63 | 115907.586 | 129446.06 | 0 | 140130.36 | 0 |
| CCKAR | P32238 | 0 | 0 | 0 | 0 | 0 |
| CCM2 | Q9BSQ5-2 | 0 | 108252.56 | 0 | 0 | 0 |
| CCND2 | P30279 | 0 | 0 | 0 | 0 | 0 |
| CCNL1 | Q9UK58-4 | 0 | 0 | 0 | 0 | 0 |
| CCNL1 | Q9UK58-6 | 0 | 0 | 0 | 0 | 0 |
| CCNY | Q8ND76-2 | 0 | 0 | 122633 | 0 | 0 |
| CCNYL1 | Q8N7R7-2 | 0 | 0 | 0 | 0 | 0 |
| CCP110 | O43303-2 | 0 | 0 | 0 | 0 | 0 |
| CCS | O14618 | 0 | 0 | 0 | 0 | 0 |
| CCT2 | P78371 | 1754702.09 | 1311729.373 | 1161325.884 | 1413336.306 | 0 |
| CCT3 | P49368 | 1753976.02 | 1160536.7 | 1332526.62 | 1309205.707 | 0 |
| CCT4 | P50991 | 518723.22 | 841822.354 | 1016320.303 | 987221.626 | 0 |
| CCT5 | P48643 | 2030767.616 | 1688327.43 | 1001753.755 | 1663067.007 | 0 |
| CCT6A | P40227 | 1317209.52 | 1020634.096 | 1222595.111 | 1106262.677 | 0 |
| CCT7 | Q99832 | 842424.81 | 683003.62 | 763105.124 | 721953.726 | 0 |
| CCT8 | P50990 | 525378.44 | 692505.8 | 741363.06 | 503612.25 | 0 |
| CCT8 | P50990-2 | 0 | 59149.945 | 118381.267 | 118606 | 0 |
| CD109 | Q6YHK3 | 0 | 87828.125 | 0 | 99110.99 | 0 |
| CD109 | Q6YHK3-2 | 0 | 0 | 0 | 0 | 0 |
| CD14 | P08571 | 0 | 0 | 0 | 0 | 0 |
| CD163 | Q86VB7-2 | 0 | 0 | 0 | 0 | 0 |
| CD200 | P41217-2 | 0 | 0 | 0 | 0 | 0 |
| CD244 | Q9BZW8-2 | 0 | 0 | 0 | 0 | 0 |
| CD248 | Q9HCU0 | 0 | 0 | 0 | 0 | 0 |
| CD276 | Q5ZPR3-4 | 0 | 632736.25 | 837145.94 | 556969.75 | 0 |
| CD276 | Q5ZPR3-3 | 0 | 0 | 35233.27 | 42230.637 | 0 |
| CD2AP | Q9Y5K6 | 0 | 0 | 0 | 0 | 0 |

| Gene | ID | s1_11 | s1_12 | s1_13 | s1_14 | s1_15 |
|---|---|---|---|---|---|---|
| CD2BP2 | O95400 | 654480.842 | 195924.457 | 169589.16 | 180433.2 | 0 |
| CD34 | P28906 | 0 | 0 | 0 | 0 | 0 |
| CD34 | P28906-2 | 0 | 0 | 0 | 0 | 0 |
| CD36 | P16671 | 0 | 0 | 0 | 0 | 0 |
| CD36 | P16671-3 | 0 | 0 | 0 | 0 | 0 |
| CD44 | P16070-17 | 0 | 0 | 0 | 0 | 0 |
| CD44 | P16070-10 | 0 | 0 | 38018.63 | 0 | 0 |
| CD47 | Q08722-4 | 0 | 0 | 0 | 0 | 0 |
| CD59 | P13987-2 | 0 | 0 | 0 | 0 | 0 |
| CD5L | O43866 | 0 | 0 | 0 | 0 | 0 |
| CD63 | P08962-2 | 0 | 0 | 0 | 0 | 0 |
| CD68 | P34810-2 | 0 | 0 | 0 | 0 | 0 |
| CD81 | P60033 | 0 | 294391.22 | 958062.48 | 294628.7 | 0 |
| CD9 | P21926 | 0 | 0 | 0 | 0 | 0 |
| CD93 | Q9NPY3 | 0 | 0 | 0 | 0 | 0 |
| CD99 | P14209-3 | 0 | 0 | 0 | 0 | 0 |
| CD99L2 | Q8TCZ2-2 | 0 | 0 | 0 | 0 | 0 |
| CDA | P32320 | 0 | 0 | 0 | 0 | 0 |
| CDC16 | Q13042-2 | 0 | 0 | 0 | 0 | 0 |
| CDC23 | Q9UJX2-3 | 0 | 0 | 0 | 0 | 0 |
| CDC27 | P30260-2 | 0 | 0 | 0 | 0 | 0 |
| CDC37 | Q16543 | 1751581.71 | 1494983.2 | 881926.741 | 509087.85 | 0 |
| CDC40 | O60508 | 43894.906 | 27288.521 | 56561.812 | 46216.36 | 0 |
| CDC42 | P60953 | 562894.25 | 674975.75 | 956158.1 | 861780.41 | 0 |
| CDC42BPB | Q9Y5S2 | 0 | 73255.35 | 0 | 99748.59 | 0 |
| CDC42EP1 | Q00587-2 | 0 | 0 | 0 | 0 | 0 |
| CDC42EP2 | O14613 | 0 | 0 | 0 | 0 | 0 |
| CDC42EP4 | Q9H3Q1 | 315884.4 | 0 | 0 | 171954.9 | 0 |
| CDC42EP5 | Q6NZY7 | 0 | 0 | 0 | 0 | 0 |
| CDC5L | Q99459 | 664633.195 | 434986.87 | 583194.26 | 516324.795 | 0 |
| CDC73 | Q6P1J9 | 0 | 197338.536 | 0 | 172592.23 | 0 |
| CDH1 | P12830-2 | 0 | 0 | 0 | 0 | 0 |
| CDH11 | P55287 | 0 | 148087.11 | 220651.48 | 210409.1 | 0 |
| CDH11 | P55287-2 | 0 | 0 | 51181.08 | 0 | 0 |
| CDH13 | P55290-4 | 0 | 0 | 0 | 0 | 0 |
| CDH15 | P55291 | 0 | 0 | 0 | 0 | 0 |
| CDH2 | P19022-2 | 0 | 194795.83 | 315349.18 | 212243.117 | 0 |
| CDH5 | P33151-2 | 0 | 0 | 0 | 0 | 0 |
| CDIPT | O14735-3 | 0 | 0 | 25993.955 | 11455.042 | 0 |
| CDK1 | P06493 | 496333.03 | 0 | 171177.84 | 0 | 0 |
| CDK11B | P21127-10 | 0 | 46766.195 | 36636.58 | 0 | 0 |
| CDK13 | Q14004-2 | 0 | 63790.395 | 0 | 0 | 0 |
| CDK2 | P24941-2 | 0 | 159279.98 | 288342.62 | 175833.52 | 0 |

| Gene | ID | s1_11 | s1_12 | s1_13 | s1_14 | s1_15 |
|---|---|---|---|---|---|---|
| CDK2AP1 | O14519 | 0 | 0 | 0 | 0 | 0 |
| CDK2AP1 | O14519-2 | 0 | 0 | 0 | 0 | 0 |
| CDK5 | Q00535-2 | 0 | 0 | 0 | 0 | 0 |
| CDK5RAP2 | Q96SN8-2 | 0 | 0 | 0 | 0 | 0 |
| CDK5RAP3 | Q96JB5 | 0 | 75150.016 | 0 | 79865.85 | 0 |
| CDK5RAP3 | Q96JB5-2 | 0 | 0 | 0 | 0 | 0 |
| CDK6 | Q00534 | 0 | 0 | 0 | 129593.984 | 0 |
| CDKN1C | P49918-2 | 0 | 0 | 0 | 0 | 0 |
| CDKN2AIP | Q9NXV6 | 0 | 0 | 0 | 0 | 0 |
| CDKN2AIPNL | Q96HQ2 | 275064.22 | 141017.1 | 0 | 91062.71 | 0 |
| CDNF | Q49AH0-2 | 0 | 0 | 0 | 0 | 0 |
| CDON | Q4KMG0-2 | 0 | 0 | 0 | 0 | 0 |
| CDS2 | O95674 | 0 | 0 | 0 | 0 | 0 |
| CDSN | Q15517 | 0 | 0 | 0 | 0 | 0 |
| CDV3 | Q9UKY7-2 | 172315 | 0 | 0 | 0 | 0 |
| CDYL | Q9Y232-2 | 0 | 0 | 0 | 0 | 0 |
| CEACAM8 | P31997 | 0 | 0 | 0 | 0 | 0 |
| CEBPZ | Q03701 | 0 | 87988.66 | 0 | 0 | 0 |
| CEFIP | Q711Q0 | 0 | 0 | 0 | 0 | 0 |
| CELF1 | Q92879-4 | 233105.53 | 257055.06 | 0 | 213673.53 | 0 |
| CELF1 | Q92879-2 | 0 | 42144.86 | 54036.57 | 13935.707 | 0 |
| CELF2 | O95319-2 | 0 | 220673.75 | 0 | 0 | 0 |
| CEMIP2 | Q9UHN6-2 | 0 | 0 | 0 | 0 | 0 |
| CENPC | Q03188-2 | 0 | 0 | 0 | 0 | 0 |
| CENPC | Q03188 | 0 | 68431.5 | 0 | 0 | 0 |
| CENPP | Q6IPU0 | 0 | 0 | 0 | 0 | 0 |
| CENPV | Q7Z7K6 | 0 | 545616.44 | 0 | 639215.94 | 0 |
| CENPV | Q7Z7K6-3 | 0 | 0 | 0 | 0 | 0 |
| CEP135 | Q66GS9 | 0 | 0 | 0 | 0 | 0 |
| CEP170 | Q5SW79-2 | 0 | 193012.75 | 0 | 0 | 0 |
| CEP170 | Q5SW79-3 | 0 | 55572.74 | 71303.33 | 18457.398 | 0 |
| CEP192 | Q8TEP8-1 | 0 | 0 | 0 | 0 | 0 |
| CEP250 | Q9BV73 | 0 | 0 | 0 | 0 | 0 |
| CEP41 | Q9BYV8 | 0 | 0 | 0 | 0 | 0 |
| CEP43 | O95684-2 | 208009.75 | 0 | 0 | 88973.94 | 0 |
| CEP97 | Q8IW35-2 | 0 | 0 | 0 | 0 | 0 |
| CEPT1 | Q9Y6K0 | 0 | 0 | 0 | 0 | 0 |
| CERS2 | Q96G23 | 0 | 0 | 44858.24 | 0 | 0 |
| CERS4 | Q9HA82 | 0 | 0 | 0 | 0 | 0 |
| CERS6 | Q6ZMG9-2 | 0 | 0 | 0 | 0 | 0 |
| CERT1 | Q9Y5P4-2 | 0 | 0 | 0 | 0 | 0 |
| CES1 | P23141-2 | 0 | 0 | 0 | 0 | 0 |
| CES2 | O00748-4 | 0 | 0 | 0 | 0 | 0 |

| Gene | ID | s1_11 | s1_12 | s1_13 | s1_14 | s1_15 |
|---|---|---|---|---|---|---|
| CES4A | Q5XG92-2 | 0 | 0 | 0 | 0 | 0 |
| CETN2 | P41208 | 514568.38 | 375259.56 | 0 | 0 | 0 |
| CFAP20 | Q9Y6A4 | 0 | 0 | 0 | 0 | 0 |
| CFAP298 | P57076 | 0 | 0 | 0 | 0 | 0 |
| CFAP36 | Q96G28-2 | 0 | 0 | 0 | 0 | 0 |
| CFB | P00751 | 0 | 0 | 0 | 0 | 0 |
| CFD | P00746 | 0 | 0 | 0 | 0 | 0 |
| CFDP1 | Q9UEE9 | 0 | 0 | 0 | 0 | 0 |
| CFH | P08603 | 0 | 0 | 0 | 0 | 0 |
| CFHR1 | Q03591 | 0 | 0 | 0 | 0 | 0 |
| CFI | P05156 | 6639404 | 0 | 2882242.2 | 0 | 0 |
| CFL1 | P23528 | 13483168.2 | 6532447.3 | 8756753.91 | 9184811.82 | 101205.375 |
| CFL2 | Q9Y281 | 3927133.45 | 2764091.26 | 3300454.43 | 3047999.67 | 0 |
| CFL2 | Q9Y281-3 | 0 | 0 | 29656.803 | 105679.37 | 0 |
| CFP | P27918 | 0 | 0 | 0 | 0 | 0 |
| CGGBP1 | Q9UFW8 | 0 | 0 | 0 | 0 | 0 |
| CHAD | O15335 | 0 | 0 | 0 | 0 | 0 |
| CHADL | Q6NUI6-2 | 0 | 0 | 0 | 0 | 0 |
| CHAF1A | Q13111-3 | 0 | 0 | 0 | 0 | 0 |
| CHAF1A | Q13111 | 0 | 0 | 0 | 0 | 0 |
| CHAF1B | Q13112 | 0 | 0 | 0 | 0 | 0 |
| CHAMP1 | Q96JM3 | 52371.477 | 91972.536 | 379566.03 | 50282.79 | 0 |
| CHCHD10 | Q8WYQ3 | 0 | 0 | 0 | 0 | 0 |
| CHCHD2 | Q9Y6H1 | 0 | 0 | 0 | 0 | 0 |
| CHCHD2P9 | Q5T1J5 | 0 | 0 | 0 | 0 | 0 |
| CHCHD3 | Q9NX63 | 67590.66 | 89914.766 | 134742.986 | 67745.664 | 0 |
| CHCHD6 | Q9BRQ6 | 0 | 0 | 0 | 0 | 0 |
| CHD3 | Q12873-2 | 391914.24 | 562792.62 | 436104.83 | 511986.098 | 0 |
| CHD4 | Q14839-2 | 387075.88 | 465262.55 | 489584.844 | 451521.865 | 0 |
| CHD8 | Q9HCK8-2 | 0 | 0 | 0 | 0 | 0 |
| CHDH | Q8NE62 | 0 | 0 | 0 | 0 | 0 |
| CHERP | Q8IWX8 | 0 | 50574.45 | 45054.637 | 161001.594 | 0 |
| CHID1 | Q9BWS9-2 | 0 | 0 | 0 | 0 | 0 |
| CHIT1 | Q13231-2 | 0 | 0 | 0 | 0 | 0 |
| CHKB | Q9Y259 | 0 | 49160.418 | 0 | 43781.67 | 0 |
| CHMP2A | O43633 | 0 | 0 | 0 | 0 | 0 |
| CHMP2B | Q9UQN3-2 | 0 | 0 | 0 | 0 | 0 |
| CHMP3 | Q9Y3E7-2 | 0 | 0 | 0 | 0 | 0 |
| CHMP4A | Q9BY43-2 | 380908.16 | 0 | 0 | 0 | 0 |
| CHMP4B | Q9H444 | 533923.836 | 187091.947 | 354344.805 | 277538.64 | 0 |
| CHMP5 | Q9NZZ3 | 336571.38 | 165224.337 | 112955.61 | 203486.25 | 0 |
| CHMP6 | Q96FZ7 | 0 | 0 | 0 | 0 | 0 |
| CHMP7 | Q8WUX9 | 0 | 75522.64 | 0 | 56033.207 | 0 |

| Gene | ID | s1_11 | s1_12 | s1_13 | s1_14 | s1_15 |
|---|---|---|---|---|---|---|
| CHN1 | P15882-3 | 0 | 0 | 0 | 0 | 0 |
| CHORDC1 | Q9UHD1 | 0 | 0 | 0 | 0 | 0 |
| CHP1 | Q99653 | 0 | 112007.697 | 43757.18 | 76658.23 | 0 |
| CHRAC1 | Q9NRG0 | 0 | 0 | 0 | 0 | 0 |
| CHST14 | Q8NCH0 | 0 | 0 | 0 | 0 | 0 |
| CHST3 | Q7LGC8 | 0 | 0 | 0 | 0 | 0 |
| CHST9 | Q7L1S5 | 0 | 0 | 0 | 0 | 0 |
| CHSY1 | Q86X52 | 0 | 0 | 0 | 0 | 0 |
| CHTOP | Q9Y3Y2-3 | 101239.77 | 150719.61 | 119273.01 | 291607.923 | 0 |
| CIAO1 | O76071 | 0 | 0 | 0 | 0 | 0 |
| CIAO2A | Q9H5X1 | 0 | 0 | 0 | 0 | 0 |
| CIAO2B | Q9Y3D0 | 0 | 0 | 0 | 0 | 0 |
| CIAO3 | Q9H6Q4-3 | 0 | 0 | 0 | 0 | 0 |
| CIAPIN1 | Q6FI81-3 | 0 | 148849.12 | 0 | 94080.4 | 0 |
| CIC | Q96RK0 | 0 | 0 | 0 | 0 | 0 |
| CILP | O75339 | 0 | 0 | 0 | 0 | 0 |
| CILP2 | Q8IUL8 | 0 | 0 | 0 | 0 | 0 |
| CIRBP | Q14011 | 2482799.72 | 4044690.8 | 2657250.23 | 3768325.35 | 0 |
| CIRBP | Q14011-2 | 0 | 74251.695 | 47778.152 | 0 | 0 |
| CISD1 | Q9NZ45 | 0 | 0 | 0 | 0 | 0 |
| CISD2 | Q8N5K1 | 0 | 0 | 0 | 0 | 0 |
| CIZ1 | Q9ULV3-5 | 60397.12 | 45075.227 | 52904.53 | 37584.523 | 0 |
| CKAP4 | Q07065 | 1038711.88 | 861262.136 | 2193820 | 1578080.12 | 0 |
| CKAP5 | Q14008-2 | 0 | 97835.516 | 28406.97 | 77663.14 | 0 |
| CKB | P12277 | 25397709.9 | 22487648.6 | 52787885.76 | 22763370.14 | 135574.8 |
| CKM | P06732 | 3746746.69 | 857668.95 | 9218495.24 | 1518920.41 | 1962562.24 |
| CKMT1A | P12532-2 | 0 | 0 | 0 | 0 | 0 |
| CKMT2 | P17540 | 0 | 0 | 0 | 0 | 0 |
| CLASP1 | Q7Z460 | 0 | 161496.88 | 187119.64 | 196001.86 | 0 |
| CLASP1 | Q7Z460-5 | 0 | 0 | 0 | 0 | 0 |
| CLASP2 | O75122 | 0 | 0 | 0 | 0 | 0 |
| CLASP2 | O75122-3 | 0 | 0 | 0 | 0 | 0 |
| CLC | Q05315 | 0 | 0 | 0 | 0 | 0 |
| CLCC1 | Q96S66-2 | 0 | 0 | 0 | 0 | 0 |
| CLCN5 | P51795-2 | 0 | 0 | 28306.516 | 0 | 0 |
| CLCN6 | P51797-5 | 0 | 0 | 0 | 0 | 0 |
| CLDND1 | Q9NY35-2 | 0 | 0 | 0 | 0 | 0 |
| CLEC3B | P05452 | 0 | 0 | 0 | 0 | 0 |
| CLGN | O14967 | 0 | 0 | 0 | 0 | 0 |
| CLIC1 | O00299 | 1282799.325 | 945538.2 | 1172157.152 | 1153662.34 | 0 |
| CLIC3 | O95833 | 0 | 0 | 0 | 0 | 0 |
| CLIC4 | Q9Y696 | 650993.7705 | 689449.5 | 696551.267 | 760816.45 | 0 |
| CLIC5 | Q9NZA1-2 | 0 | 0 | 0 | 0 | 0 |

| Gene | ID | s1_11 | s1_12 | s1_13 | s1_14 | s1_15 |
|---|---|---|---|---|---|---|
| CLINT1 | Q14677-3 | 0 | 38020.113 | 0 | 0 | 0 |
| CLIP1 | P30622-1 | 0 | 0 | 0 | 0 | 0 |
| CLIP2 | Q9UDT6-2 | 0 | 189765.36 | 43382.633 | 166143.05 | 0 |
| CLMP | Q9H6B4 | 0 | 0 | 0 | 0 | 0 |
| CLN6 | Q9NWW5 | 0 | 0 | 0 | 0 | 0 |
| CLNS1A | P54105 | 358267 | 162020.546 | 308499.643 | 125766.336 | 0 |
| CLPB | Q9H078-2 | 0 | 0 | 0 | 0 | 0 |
| CLPP | Q16740 | 0 | 0 | 0 | 0 | 0 |
| CLPTM1 | O96005-3 | 0 | 0 | 0 | 0 | 0 |
| CLPTM1L | Q96KA5-2 | 0 | 0 | 18672.412 | 0 | 0 |
| CLPX | O76031 | 0 | 0 | 0 | 0 | 0 |
| CLSTN1 | O94985-2 | 0 | 89309.53 | 0 | 91501.18 | 0 |
| CLTA | P09496-3 | 0 | 0 | 0 | 0 | 0 |
| CLTB | P09497-2 | 0 | 0 | 0 | 0 | 0 |
| CLTC | Q00610-2 | 496431.523 | 578646.704 | 1082759.66 | 1046561.035 | 0 |
| CLU | P10909-2 | 0 | 0 | 276250.925 | 153217.73 | 0 |
| CLUH | O75153 | 0 | 0 | 0 | 0 | 0 |
| CLYBL | Q8N0X4 | 0 | 0 | 0 | 0 | 0 |
| CMA1 | P23946 | 0 | 0 | 0 | 0 | 0 |
| CMAS | Q8NFW8 | 0 | 0 | 0 | 0 | 0 |
| CMBL | Q96DG6 | 0 | 0 | 0 | 0 | 0 |
| CMC1 | Q7Z7K0 | 0 | 0 | 0 | 0 | 0 |
| CMPK1 | P30085-3 | 226223.67 | 264120.22 | 323642.06 | 396656.56 | 0 |
| CMSS1 | Q9BQ75-2 | 0 | 0 | 0 | 0 | 0 |
| CMTR1 | Q8N1G2 | 0 | 77863.15 | 0 | 91824.01 | 0 |
| CMYA5 | Q8N3K9 | 0 | 0 | 0 | 0 | 0 |
| CNBP | P62633-2 | 131232.1 | 198675.03 | 523507.35 | 282607.93 | 0 |
| CNBP | P62633-4 | 131232.1 | 200347.25 | 540293.03 | 286098.95 | 0 |
| CNDP2 | Q96KP4 | 566716.6 | 838801.177 | 759368.3 | 897945.966 | 0 |
| CNDP2 | Q96KP4-2 | 0 | 0 | 0 | 0 | 0 |
| CNIH1 | O95406 | 0 | 0 | 14982.227 | 0 | 0 |
| CNIH4 | Q9P003 | 0 | 0 | 0 | 0 | 0 |
| CNMD | O75829-2 | 0 | 0 | 141709.567 | 59665.836 | 0 |
| CNN1 | P51911 | 0 | 0 | 0 | 0 | 0 |
| CNN1 | P51911-2 | 0 | 0 | 0 | 0 | 0 |
| CNN2 | Q99439 | 397005.595 | 267882.145 | 127986.715 | 275105.87 | 0 |
| CNN3 | Q15417 | 1014843.03 | 841389.005 | 1105302.114 | 863647.055 | 0 |
| CNNM3 | Q8NE01-2 | 0 | 0 | 0 | 0 | 0 |
| CNOT1 | A5YKK6 | 0 | 158897.14 | 0 | 168585.44 | 0 |
| CNOT1 | A5YKK6-2 | 0 | 0 | 37588.977 | 0 | 0 |
| CNOT10 | Q9H9A5-2 | 0 | 0 | 0 | 0 | 0 |
| CNOT11 | Q9UKZ1 | 0 | 0 | 0 | 0 | 0 |
| CNOT2 | Q9NZN8-5 | 0 | 0 | 0 | 0 | 0 |

| Gene | ID | s1_11 | s1_12 | s1_13 | s1_14 | s1_15 |
|---|---|---|---|---|---|---|
| CNOT2 | Q9NZN8-4 | 0 | 0 | 0 | 0 | 0 |
| CNOT3 | O75175 | 256427.16 | 30675.81 | 0 | 0 | 0 |
| CNOT4 | O95628-10 | 0 | 0 | 0 | 0 | 0 |
| CNOT7 | Q9UIV1-2 | 0 | 0 | 0 | 0 | 0 |
| CNOT9 | Q92600-2 | 0 | 0 | 0 | 0 | 0 |
| CNP | P09543-2 | 0 | 190160.5 | 0 | 162267.95 | 0 |
| CNPY2 | Q9Y2B0 | 0 | 0 | 0 | 0 | 0 |
| CNPY3 | Q9BT09 | 0 | 0 | 0 | 0 | 0 |
| CNPY4 | Q8N129 | 0 | 226916.64 | 0 | 0 | 0 |
| CNRIP1 | Q96F85-2 | 0 | 0 | 0 | 0 | 0 |
| CNTFR | P26992 | 0 | 0 | 0 | 0 | 0 |
| CNTN1 | Q12860-2 | 0 | 0 | 0 | 0 | 0 |
| CNTN2 | Q02246 | 0 | 0 | 0 | 0 | 0 |
| CNTNAP1 | P78357 | 0 | 0 | 0 | 0 | 0 |
| COA3 | Q9Y2R0 | 0 | 0 | 0 | 0 | 0 |
| COASY | Q13057-2 | 0 | 0 | 0 | 0 | 0 |
| COBL | O75128-2 | 0 | 0 | 0 | 0 | 0 |
| COG1 | Q8WTW3 | 0 | 0 | 0 | 0 | 0 |
| COG2 | Q14746-2 | 0 | 0 | 0 | 0 | 0 |
| COG3 | Q96JB2-2 | 0 | 0 | 0 | 0 | 0 |
| COG3 | Q96JB2 | 0 | 0 | 0 | 0 | 0 |
| COG4 | Q9H9E3 | 0 | 0 | 0 | 0 | 0 |
| COG5 | Q9UP83-2 | 0 | 0 | 0 | 0 | 0 |
| COG6 | Q9Y2V7-2 | 0 | 0 | 0 | 0 | 0 |
| COG8 | Q96MW5 | 0 | 0 | 0 | 0 | 0 |
| COIL | P38432 | 0 | 0 | 0 | 0 | 0 |
| COL11A1 | P12107-2 | 0 | 162796.23 | 414595.38 | 165883 | 0 |
| COL11A1 | P12107-3 | 0 | 147100.56 | 892307.8 | 201047.38 | 0 |
| COL11A2 | P13942-2 | 0 | 326422.863 | 831300.5 | 736196.6 | 0 |
| COL11A2 | P13942-8 | 0 | 0 | 2380795.5 | 278498.22 | 0 |
| COL12A1 | Q99715 | 0 | 355806.404 | 976023.98 | 972416.89 | 0 |
| COL14A1 | Q05707-2 | 0 | 92803.48 | 447462.8 | 217613.44 | 0 |
| COL14A1 | Q05707 | 45559.32 | 43966.96 | 224809.82 | 142956.767 | 0 |
| COL15A1 | P39059 | 32052.098 | 66174.885 | 394216.307 | 246096.01 | 0 |
| COL16A1 | Q07092-2 | 0 | 0 | 0 | 0 | 0 |
| COL16A1 | Q07092 | 0 | 0 | 132711.42 | 0 | 0 |
| COL18A1 | P39060-1 | 99627.164 | 119048.879 | 57504.52 | 221335.146 | 0 |
| COL19A1 | Q14993 | 0 | 0 | 0 | 0 | 0 |
| COL1A1 | P02452 | 393289.52 | 1509821.666 | 11524388.28 | 1031036.12 | 205371.56 |
| COL1A2 | P08123 | 477875.04 | 2670874.09 | 12712394.56 | 2045468.65 | 293772.13 |
| COL21A1 | Q96P44-3 | 0 | 0 | 154130.716 | 40373.89 | 0 |
| COL22A1 | Q8NFW1-2 | 0 | 0 | 0 | 0 | 0 |
| COL26A1 | Q96A83-2 | 39316.51 | 52965.78 | 119993.916 | 111285.723 | 0 |

| Gene | ID | s1_11 | s1_12 | s1_13 | s1_14 | s1_15 |
| --- | --- | --- | --- | --- | --- | --- |
| COL27A1 | Q8IZC6 | 0 | 0 | 0 | 0 | 0 |
| COL2A1 | P02458 | 39156.496 | 821791.86 | 7143670 | 1016530.72 | 0 |
| COL3A1 | P02461 | 95135.727 | 1162557.807 | 6141144.365 | 1480269.4 | 0 |
| COL4A1 | P02462 | 70335.15 | 38502.1 | 164806.108 | 91688 | 0 |
| COL4A2 | P08572 | 84105.59 | 77178.557 | 121257.415 | 42371.387 | 0 |
| COL4A6 | Q14031-2 | 0 | 0 | 0 | 0 | 0 |
| COL5A1 | P20908 | 0 | 303119.63 | 462002.231 | 491951.723 | 0 |
| COL5A2 | P05997 | 0 | 64465.465 | 249939.34 | 409871.892 | 0 |
| COL5A3 | P25940 | 0 | 0 | 3275261 | 0 | 0 |
| COL6A1 | P12109 | 208749.625 | 450108.56 | 811423.44 | 640867.93 | 223432.95 |
| COL6A2 | P12110 | 161698.74 | 422859.58 | 962389.69 | 594391.39 | 221273.69 |
| COL6A2 | P12110-2 | 94773.04 | 153141.75 | 233955.62 | 203750 | 99260.6 |
| COL6A3 | P12111-2 | 158021.6 | 164031.11 | 467566.84 | 425698.4 | 0 |
| COL6A3 | P12111 | 260858.324 | 358797.25 | 845561.62 | 640599.88 | 178326.847 |
| COL6A6 | A6NMZ7 | 43474.34 | 0 | 100860.048 | 167221.3 | 0 |
| COL7A1 | Q02388-2 | 0 | 0 | 0 | 0 | 0 |
| COL8A2 | P25067 | 0 | 0 | 0 | 0 | 0 |
| COL9A1 | P20849 | 0 | 391191.76 | 2153609.22 | 1295824.7 | 0 |
| COL9A2 | Q14055 | 0 | 59475.855 | 4108694.31 | 645740.9 | 0 |
| COL9A3 | Q14050 | 0 | 76131.07 | 895460.42 | 483016.93 | 0 |
| COLEC12 | Q5KU26 | 0 | 0 | 0 | 0 | 0 |
| COLGALT1 | Q8NBJ5 | 0 | 172441.42 | 0 | 0 | 0 |
| COLGALT2 | Q8IYK4 | 0 | 0 | 0 | 0 | 0 |
| COMMD1 | Q8N668 | 0 | 81973.18 | 0 | 98426.06 | 0 |
| COMMD10 | Q9Y6G5 | 0 | 0 | 0 | 0 | 0 |
| COMMD2 | Q86X83-2 | 0 | 114844.19 | 0 | 145259.34 | 0 |
| COMMD3 | Q9UBI1 | 0 | 0 | 228824.53 | 161037.2 | 0 |
| COMMD4 | Q9H0A8 | 0 | 0 | 0 | 0 | 0 |
| COMMD6 | Q7Z4G1-2 | 0 | 0 | 0 | 0 | 0 |
| COMMD7 | Q86VX2-2 | 0 | 96536.7 | 0 | 87903.57 | 0 |
| COMMD8 | Q9NX08 | 0 | 0 | 0 | 0 | 0 |
| COMMD9 | Q9P000 | 0 | 108192.305 | 331546.38 | 144089.48 | 0 |
| COMP | P49747 | 0 | 0 | 0 | 0 | 0 |
| COMP | P49747-2 | 0 | 0 | 0 | 0 | 0 |
| COMT | P21964-2 | 42017.37 | 148588.53 | 30524.617 | 141071.36 | 0 |
| COPA | P53621-2 | 423525.97 | 670730.41 | 947747.94 | 684605.839 | 0 |
| COPB1 | P53618 | 305153.28 | 587897.53 | 708145.26 | 655306.99 | 0 |
| COPB2 | P35606 | 610097.58 | 731577.375 | 1184807.72 | 889002.28 | 0 |
| COPB2 | P35606-2 | 0 | 0 | 50005.55 | 70594.73 | 0 |
| COPE | O14579 | 781049.4 | 204331.504 | 481813.385 | 262314.126 | 0 |
| COPE | O14579-2 | 0 | 0 | 0 | 0 | 0 |
| COPG1 | Q9Y678 | 395314.12 | 423857 | 933968.054 | 473345.156 | 0 |
| COPG2 | Q9UBF2 | 0 | 459906.303 | 1246528.2 | 491177.78 | 0 |

| Gene | ID | s1_11 | s1_12 | s1_13 | s1_14 | s1_15 |
| --- | --- | --- | --- | --- | --- | --- |
| COPG2 | Q9UBF2-2 | 0 | 0 | 38615.19 | 0 | 0 |
| COPS2 | P61201-2 | 0 | 104565.65 | 0 | 0 | 0 |
| COPS3 | Q9UNS2 | 431916.9 | 238667.88 | 552773.72 | 333726.367 | 0 |
| COPS4 | Q9BT78 | 507889.28 | 273808 | 465611.343 | 350027.976 | 0 |
| COPS4 | Q9BT78-2 | 0 | 0 | 0 | 0 | 0 |
| COPS5 | Q92905 | 322284.1 | 170779.293 | 165581.7 | 147136.06 | 0 |
| COPS6 | Q7L5N1 | 0 | 156913.412 | 203369.96 | 149002.95 | 0 |
| COPS7A | Q9UBW8 | 0 | 111025.41 | 6000.035 | 0 | 0 |
| COPS7B | Q9H9Q2 | 187579.08 | 81756.125 | 0 | 101037.93 | 0 |
| COPS8 | Q99627 | 189366.78 | 192470.938 | 362999.86 | 219715.47 | 0 |
| COPZ1 | P61923 | 379742.56 | 200694.7 | 373802.62 | 232273.22 | 0 |
| COPZ1 | P61923-4 | 0 | 0 | 0 | 0 | 0 |
| COPZ2 | Q9P299 | 0 | 0 | 0 | 0 | 0 |
| COQ10A | Q96MF6-2 | 0 | 0 | 0 | 0 | 0 |
| COQ3 | Q9NZJ6 | 0 | 0 | 0 | 0 | 0 |
| COQ5 | Q5HYK3 | 0 | 0 | 0 | 0 | 0 |
| COQ6 | Q9Y2Z9-3 | 0 | 0 | 0 | 0 | 0 |
| COQ7 | Q99807-2 | 0 | 0 | 0 | 0 | 0 |
| COQ8A | Q8NI60 | 38030.06 | 0 | 0 | 0 | 0 |
| COQ9 | O75208 | 0 | 75401.49 | 0 | 0 | 0 |
| CORO1A | P31146 | 0 | 188700.2 | 0 | 174147.84 | 0 |
| CORO1B | Q9BR76 | 374403.96 | 309004.924 | 31820.104 | 134075.78 | 0 |
| CORO1C | Q9ULV4-2 | 310535.05 | 613331.94 | 948796.15 | 827180.25 | 0 |
| CORO6 | Q6QEF8-3 | 0 | 0 | 0 | 0 | 0 |
| CORO6 | Q6QEF8-5 | 0 | 0 | 0 | 0 | 0 |
| CORO7 | P57737-3 | 39494.766 | 186777.26 | 76375.02 | 158838.087 | 0 |
| COTL1 | Q14019 | 931133 | 478938.5 | 673876.2 | 593396 | 0 |
| COX11 | Q9Y6N1 | 0 | 0 | 0 | 0 | 0 |
| COX11 | Q9Y6N1-2 | 0 | 0 | 0 | 0 | 0 |
| COX17 | Q14061 | 0 | 0 | 0 | 0 | 0 |
| COX20 | Q5RI15-2 | 0 | 0 | 0 | 0 | 0 |
| COX4I1 | P13073 | 57825.855 | 61995.156 | 84712.82 | 0 | 0 |
| COX5A | P20674 | 136721.06 | 125769.446 | 110632.29 | 147735.83 | 88857.11 |
| COX5B | P10606 | 0 | 62303.2 | 162990.195 | 0 | 0 |
| COX6A1 | P12074 | 0 | 0 | 0 | 0 | 0 |
| COX6A2 | Q02221 | 0 | 0 | 0 | 0 | 0 |
| COX6B1 | P14854 | 84942.29 | 0 | 17857.82 | 0 | 0 |
| COX6C | P09669 | 0 | 0 | 0 | 0 | 0 |
| COX7A1 | P24310 | 0 | 0 | 0 | 0 | 0 |
| COX7A2 | P14406 | 0 | 67959.35 | 139591.16 | 0 | 0 |
| COX7A2L | O14548 | 0 | 35186.25 | 0 | 0 | 0 |
| COX7C | P15954 | 0 | 0 | 0 | 0 | 0 |
| CP | P00450 | 0 | 0 | 0 | 0 | 0 |

| Gene | ID | s1_11 | s1_12 | s1_13 | s1_14 | s1_15 |
| --- | --- | --- | --- | --- | --- | --- |
| CPA3 | P15088 | 0 | 0 | 0 | 0 | 0 |
| CPE | P16870-2 | 0 | 0 | 0 | 0 | 0 |
| CPEB3 | Q8NE35-2 | 0 | 0 | 0 | 0 | 0 |
| CPM | P14384 | 0 | 0 | 0 | 0 | 0 |
| CPN1 | P15169 | 0 | 0 | 0 | 0 | 0 |
| CPN2 | P22792 | 0 | 0 | 0 | 0 | 0 |
| CPNE1 | Q99829 | 296843.97 | 251433.31 | 426905.72 | 320981.28 | 0 |
| CPNE2 | Q96FN4 | 0 | 134922.52 | 207682.78 | 504621.2 | 0 |
| CPNE2 | Q96FN4-2 | 0 | 0 | 0 | 0 | 0 |
| CPNE3 | O75131 | 0 | 396321.538 | 149466.2 | 177225.05 | 0 |
| CPNE8 | Q86YQ8 | 0 | 0 | 0 | 0 | 0 |
| CPOX | P36551 | 0 | 64540.305 | 0 | 0 | 0 |
| CPPED1 | Q9BRF8 | 0 | 99512.01 | 0 | 96195.39 | 0 |
| CPQ | Q9Y646 | 0 | 0 | 0 | 0 | 0 |
| CPSF1 | Q10570 | 0 | 148691.774 | 0 | 0 | 0 |
| CPSF2 | Q9P2I0 | 0 | 153936.371 | 41300.008 | 105589.62 | 0 |
| CPSF3 | Q9UKF6 | 0 | 0 | 0 | 0 | 0 |
| CPSF4 | O95639-2 | 47412.527 | 0 | 0 | 0 | 0 |
| CPSF6 | Q16630-2 | 93062 | 283578.962 | 412518.952 | 446313.68 | 0 |
| CPSF7 | Q8N684-2 | 60271.504 | 582779.573 | 91551.745 | 462995.716 | 0 |
| CPT1A | P50416-2 | 0 | 0 | 0 | 0 | 0 |
| CPT1B | Q92523 | 47057.58 | 0 | 0 | 0 | 0 |
| CPT2 | P23786 | 0 | 85904.82 | 0 | 0 | 0 |
| CPXM1 | Q96SM3 | 0 | 0 | 0 | 97789.18 | 0 |
| CPXM2 | Q8N436 | 0 | 0 | 0 | 0 | 0 |
| CRABP1 | P29762 | 531174.93 | 2810736.625 | 2091221.382 | 2025931.58 | 0 |
| CRABP2 | P29373 | 457495.18 | 940308.314 | 429902.645 | 671447.352 | 0 |
| CRACD | Q6ZU35 | 0 | 0 | 0 | 0 | 0 |
| CRADD | P78560 | 0 | 0 | 0 | 0 | 0 |
| CRAT | P43155-2 | 0 | 0 | 205393.89 | 113011.484 | 0 |
| CRAT | P43155-3 | 0 | 0 | 0 | 0 | 0 |
| CRBN | Q96SW2-2 | 0 | 0 | 0 | 0 | 0 |
| CREB1 | P16220 | 283368.2 | 102735.368 | 272104.2 | 142368.535 | 0 |
| CREB1 | P16220-2 | 0 | 0 | 0 | 0 | 0 |
| CREB5 | Q02930-2 | 0 | 0 | 0 | 0 | 0 |
| CREBBP | Q92793 | 66913.016 | 165834.795 | 48589.746 | 103082.79 | 0 |
| CREBBP | Q92793-2 | 0 | 0 | 0 | 0 | 0 |
| CREG1 | O75629 | 0 | 0 | 0 | 0 | 0 |
| CRELD1 | Q96HD1-2 | 0 | 0 | 0 | 0 | 0 |
| CRELD1 | Q96HD1 | 0 | 0 | 0 | 0 | 0 |
| CRELD2 | Q6UXH1-4 | 0 | 0 | 0 | 0 | 0 |
| CRIP1 | P50238 | 0 | 0 | 0 | 0 | 0 |
| CRIP2 | P52943-2 | 0 | 0 | 526704.25 | 68438.43 | 0 |

| Gene | ID | s1_11 | s1_12 | s1_13 | s1_14 | s1_15 |
| --- | --- | --- | --- | --- | --- | --- |
| CRK | P46108 | 563850.44 | 239768.663 | 553932.76 | 328920.06 | 0 |
| CRKL | P46109 | 1119418.87 | 546644.188 | 829843.448 | 697150.977 | 0 |
| CRMP1 | Q14194-2 | 197788.98 | 273064.047 | 374517.99 | 176545.05 | 0 |
| CRNKL1 | Q9BZJ0-2 | 0 | 87175.43 | 0 | 73741.22 | 0 |
| CRNN | Q9UBG3 | 0 | 0 | 0 | 0 | 0 |
| CROCC | Q5TZA2 | 0 | 44314.168 | 75353.56 | 0 | 0 |
| CROCC | Q5TZA2-2 | 0 | 0 | 0 | 0 | 0 |
| CRTAP | O75718 | 0 | 0 | 0 | 0 | 0 |
| CRTC3 | Q6UUV7-3 | 0 | 0 | 0 | 33162.664 | 0 |
| CRYAB | P02511 | 623748.828 | 257777.63 | 2442211.12 | 325692.69 | 1654896.26 |
| CRYBG1 | Q9Y4K1 | 0 | 0 | 0 | 0 | 0 |
| CRYBG3 | Q68DQ2 | 0 | 0 | 0 | 0 | 0 |
| CRYL1 | Q9Y2S2 | 0 | 91564.984 | 0 | 128350.82 | 0 |
| CRYM | Q14894 | 0 | 0 | 0 | 0 | 0 |
| CRYZ | Q08257 | 337035.8 | 253343.86 | 599556.25 | 354516.16 | 0 |
| CRYZ | Q08257-3 | 0 | 38296.266 | 35678.89 | 35736.234 | 0 |
| CRYZL1 | O95825 | 258673 | 0 | 0 | 87512.68 | 0 |
| CS | O75390 | 205357.64 | 309071.982 | 706628.429 | 204833.23 | 0 |
| CSDE1 | O75534-4 | 1580504.1 | 676932 | 997368.2 | 740933.1 | 0 |
| CSDE1 | O75534-2 | 47576.17 | 55068.17 | 47656.56 | 0 | 0 |
| CSE1L | P55060-3 | 568762.2 | 532755.7 | 512838.32 | 584197.793 | 0 |
| CSGALNACT2 | Q8N6G5-2 | 0 | 0 | 0 | 0 | 0 |
| CSK | P41240 | 0 | 130078.664 | 0 | 125094.39 | 0 |
| CSN1S1 | P02662 | 119362.67 | 0 | 0 | 0 | 78750.732 |
| CSN1S2 | P02663 | 0 | 0 | 0 | 0 | 0 |
| CSN2 | P02666 | 0 | 0 | 0 | 0 | 0 |
| CSN3 | P02668 | 0 | 0 | 0 | 0 | 0 |
| CSNK1A1 | P48729-3 | 0 | 181071.77 | 0 | 105690.97 | 0 |
| CSNK1D | P48730-2 | 0 | 0 | 0 | 0 | 0 |
| CSNK2A1 | P68400 | 566022.455 | 363423.62 | 515122.2 | 503221.945 | 0 |
| CSNK2A2 | P19784 | 0 | 168055.03 | 160825.14 | 179391.52 | 0 |
| CSNK2B | P67870 | 369364.03 | 240426.94 | 455601.13 | 219197.75 | 0 |
| CSPG4 | Q6UVK1 | 0 | 266638.41 | 644184.138 | 402176.183 | 0 |
| CSRP1 | P21291 | 0 | 59098.188 | 0 | 0 | 0 |
| CSRP2 | Q16527 | 0 | 0 | 0 | 0 | 0 |
| CSRP3 | P50461 | 0 | 0 | 0 | 0 | 0 |
| CST3 | P01034 | 0 | 0 | 0 | 0 | 0 |
| CST6 | Q15828 | 0 | 0 | 0 | 0 | 0 |
| CSTB | P04080 | 270559.84 | 0 | 399624.9 | 58994.188 | 0 |
| CSTF1 | Q05048 | 51628.324 | 109635.422 | 43658.953 | 76192.414 | 0 |
| CSTF2 | P33240-2 | 59331.605 | 95781.065 | 45344.445 | 84592.322 | 0 |
| CSTF2T | Q9H0L4 | 43191.832 | 98320.43 | 50225.9 | 98132.172 | 0 |
| CSTF3 | Q12996 | 0 | 150424.89 | 52907.297 | 196931.104 | 0 |

| Gene | ID | s1_11 | s1_12 | s1_13 | s1_14 | s1_15 |
|---|---|---|---|---|---|---|
| CTBP1 | Q13363-2 | 455097.823 | 288736.333 | 664136.252 | 407203.44 | 0 |
| CTBP2 | P56545-2 | 786663.24 | 342393.304 | 711249.524 | 499816.773 | 0 |
| CTCF | P49711 | 0 | 135161.595 | 0 | 89545.97 | 0 |
| CTDNEP1 | O95476 | 0 | 0 | 0 | 0 | 0 |
| CTDP1 | Q9Y5B0-4 | 0 | 0 | 0 | 0 | 0 |
| CTDSP1 | Q9GZU7-2 | 0 | 0 | 0 | 0 | 0 |
| CTDSPL | O15194-2 | 0 | 0 | 0 | 0 | 0 |
| CTDSPL2 | Q05D32-2 | 0 | 0 | 0 | 0 | 0 |
| CTHRC1 | Q96CG8 | 0 | 0 | 45934.74 | 0 | 0 |
| CTIF | O43310-2 | 0 | 0 | 0 | 0 | 0 |
| CTNNA1 | P35221 | 482389.062 | 321624.97 | 661001.15 | 350268.51 | 0 |
| CTNNA1 | P35221-2 | 0 | 0 | 30425.262 | 26581.166 | 0 |
| CTNNA2 | P26232-2 | 303635.11 | 667884.42 | 476360.594 | 638821.027 | 0 |
| CTNNB1 | P35222 | 309438.592 | 247393.157 | 367861.94 | 222193.374 | 49770.94 |
| CTNNBL1 | Q8WYA6-4 | 0 | 155496.39 | 0 | 144117.95 | 0 |
| CTNND1 | O60716-2 | 67330.266 | 298431.55 | 420676.995 | 216769.52 | 0 |
| CTNND1 | O60716-10 | 0 | 28929.146 | 24894.094 | 21022.412 | 0 |
| CTPS1 | P17812 | 226211.22 | 180785.046 | 259641.27 | 158245.67 | 0 |
| CTPS2 | Q9NRF8 | 302227.53 | 122290.34 | 305020.5 | 130482.78 | 0 |
| CTR9 | Q6PD62 | 0 | 169827.7 | 247745.38 | 135832.61 | 0 |
| CTSA | P10619-2 | 0 | 0 | 0 | 0 | 0 |
| CTSB | P07858 | 0 | 376531.47 | 0 | 450555.66 | 0 |
| CTSC | P53634 | 230383.08 | 109539.88 | 45788.258 | 106180.6 | 0 |
| CTSD | P07339 | 883506.564 | 1124855.28 | 1267882.466 | 1289992.59 | 0 |
| CTSG | P08311 | 0 | 0 | 0 | 0 | 0 |
| CTSH | P09668 | 0 | 0 | 0 | 0 | 0 |
| CTSK | P43235 | 0 | 0 | 0 | 0 | 0 |
| CTSL | P07711 | 0 | 0 | 0 | 0 | 0 |
| CTSS | P25774-2 | 0 | 0 | 0 | 0 | 0 |
| CTSV | O60911 | 0 | 0 | 0 | 0 | 0 |
| CTSZ | Q9UBR2 | 0 | 577885.4 | 0 | 766543.9 | 0 |
| CTTN | Q14247 | 0 | 9544.828 | 283297.5 | 0 | 0 |
| CUL1 | Q13616 | 0 | 218466.58 | 315449.7 | 194716.81 | 0 |
| CUL2 | Q13617-2 | 0 | 152963.72 | 0 | 106832.016 | 0 |
| CUL3 | Q13618-2 | 0 | 191206.206 | 317073.495 | 171254.78 | 0 |
| CUL4A | Q13619 | 0 | 78456.21 | 0 | 72308.055 | 0 |
| CUL4A | Q13619-2 | 0 | 0 | 0 | 0 | 0 |
| CUL4B | Q13620-1 | 0 | 0 | 0 | 0 | 0 |
| CUL5 | Q93034 | 0 | 117860.01 | 0 | 114064.77 | 0 |
| CUL7 | Q14999-2 | 0 | 0 | 14200.458 | 88584.79 | 0 |
| CUSTOS | Q96C57 | 0 | 0 | 0 | 0 | 0 |
| CUTA | O60888-2 | 979321.4 | 505991.13 | 501285.28 | 511452.337 | 0 |
| CUTC | Q9NTM9 | 0 | 0 | 0 | 0 | 0 |

| Gene | ID | s1_11 | s1_12 | s1_13 | s1_14 | s1_15 |
| --- | --- | --- | --- | --- | --- | --- |
| CUX1 | P39880-2 | 0 | 112137.35 | 0 | 97821.34 | 0 |
| CUX1 | Q13948-10 | 0 | 0 | 0 | 0 | 0 |
| CUX2 | O14529 | 0 | 0 | 0 | 0 | 0 |
| CWC15 | Q9P013 | 0 | 175458.628 | 44971.625 | 104567.04 | 0 |
| CWC27 | Q6UX04 | 233089.9 | 164974.1 | 0 | 159634.36 | 0 |
| CWF19L1 | Q69YN2 | 0 | 0 | 0 | 0 | 0 |
| CXorf56 | Q9H5V9-2 | 0 | 0 | 0 | 0 | 0 |
| CXXC1 | Q9P0U4-2 | 0 | 0 | 0 | 0 | 0 |
| CYB5A | P00167 | 0 | 0 | 0 | 0 | 0 |
| CYB5B | O43169 | 0 | 311771.44 | 61007.168 | 308167.88 | 0 |
| CYB5R1 | Q9UHQ9 | 46959.574 | 0 | 10019.4 | 0 | 0 |
| CYB5R2 | Q6BCY4 | 0 | 128074.61 | 0 | 137800.45 | 0 |
| CYB5R2 | Q6BCY4-2 | 0 | 0 | 0 | 0 | 0 |
| CYB5R3 | P00387-2 | 310422.992 | 318197.28 | 719226.29 | 371177.536 | 0 |
| CYBB | P04839 | 0 | 0 | 0 | 0 | 0 |
| CYBC1 | Q9BQA9-2 | 0 | 0 | 0 | 0 | 0 |
| CYC1 | P08574 | 98512.198 | 127710.57 | 102221.371 | 247207.272 | 0 |
| CYCS | P99999 | 0 | 0 | 0 | 0 | 0 |
| CYFIP1 | Q7L576 | 0 | 111404.74 | 237478.935 | 146415.4 | 0 |
| CYGB | Q8WWM9 | 0 | 0 | 0 | 0 | 0 |
| CYP20A1 | Q6UW02-2 | 0 | 0 | 0 | 0 | 0 |
| CYP2G1P | Q6ZSU1 | 0 | 0 | 0 | 0 | 0 |
| CYP51A1 | Q16850-2 | 0 | 0 | 0 | 0 | 0 |
| CYP7B1 | O75881 | 0 | 0 | 0 | 0 | 0 |
| CYRIB | Q9NUQ9 | 222600.88 | 133279.12 | 317242.8 | 186933.84 | 0 |
| CYTH2 | Q99418-2 | 0 | 0 | 0 | 0 | 0 |
| CYTL1 | Q9NRR1 | 0 | 0 | 0 | 0 | 0 |
| CZIB | Q9NWV4 | 880423.004 | 111622.47 | 925952 | 270308.8 | 0 |
| D2HGDH | Q8N465-2 | 0 | 0 | 0 | 0 | 0 |
| DAB2 | P98082 | 0 | 0 | 0 | 0 | 0 |
| DAB2 | P98082-3 | 0 | 41738.16 | 57187.46 | 48987.33 | 0 |
| DACH1 | Q9UI36-2 | 0 | 0 | 0 | 0 | 0 |
| DAD1 | P61803 | 0 | 0 | 397437.3 | 0 | 0 |
| DAG1 | Q14118 | 0 | 0 | 0 | 0 | 0 |
| DAP3 | P51398-2 | 0 | 0 | 0 | 0 | 0 |
| DAPK2 | Q9UIK4-2 | 0 | 0 | 0 | 0 | 0 |
| DARS1 | P14868 | 688219 | 250796.1 | 697352.33 | 457233.53 | 0 |
| DARS1 | P14868-2 | 0 | 0 | 0 | 0 | 0 |
| DARS2 | Q6PI48 | 0 | 0 | 0 | 0 | 0 |
| DAXX | Q9UER7-2 | 0 | 82388.164 | 0 | 0 | 0 |
| DAXX | Q9UER7 | 0 | 0 | 0 | 0 | 0 |
| DAZAP1 | Q96EP5-2 | 187663.39 | 267954.148 | 127991.187 | 352982.884 | 0 |
| DBI | P07108-2 | 53048.8 | 0 | 0 | 79598.61 | 0 |

| Gene | ID | s1_11 | s1_12 | s1_13 | s1_14 | s1_15 |
| --- | --- | --- | --- | --- | --- | --- |
| DBN1 | Q16643 | 4212677.5 | 2579749.2 | 2622549.8 | 2283351 | 0 |
| DBN1 | Q16643-3 | 238153.66 | 195472.36 | 178209.77 | 272257.11 | 0 |
| DBNL | Q9UJU6-2 | 0 | 152556.75 | 0 | 230103.14 | 0 |
| DBNL | Q9UJU6 | 0 | 0 | 0 | 0 | 0 |
| DBR1 | Q9UK59 | 205711.72 | 111875.56 | 0 | 0 | 0 |
| DBT | P11182 | 0 | 88598.63 | 35796.867 | 96586.88 | 0 |
| DCAF11 | Q8TEB1 | 0 | 0 | 0 | 0 | 0 |
| DCAF6 | Q58WW2-2 | 0 | 0 | 0 | 0 | 0 |
| DCAF7 | P61962 | 728589.84 | 433860.07 | 585928.167 | 497224.08 | 0 |
| DCAF8 | Q5TAQ9 | 0 | 0 | 0 | 0 | 0 |
| DCAKD | Q8WVC6 | 0 | 0 | 0 | 0 | 0 |
| DCAKD | Q8WVC6-2 | 0 | 0 | 0 | 0 | 0 |
| DCD | P81605 | 0 | 107404.9 | 0 | 0 | 0 |
| DCDC2B | A2VCK2 | 0 | 0 | 544199.6 | 0 | 0 |
| DCHS1 | Q96JQ0 | 937350.56 | 350598.1 | 39775.277 | 636550.56 | 0 |
| DCK | P27707 | 0 | 0 | 0 | 0 | 0 |
| DCLK1 | O15075-2 | 0 | 64424.82 | 0 | 0 | 0 |
| DCN | P07585 | 0 | 244028.79 | 567387.31 | 646276.57 | 0 |
| DCP1A | Q9NPI6-2 | 0 | 0 | 0 | 0 | 0 |
| DCP1A | Q9NPI6 | 50208.78 | 41247.53 | 43259.87 | 41177.164 | 0 |
| DCP1B | Q8IZD4 | 0 | 40743.83 | 32833.395 | 0 | 0 |
| DCPS | Q96C86 | 248813.73 | 345103.97 | 0 | 297632 | 0 |
| DCTD | P32321-2 | 0 | 0 | 0 | 0 | 0 |
| DCTN1 | Q14203-3 | 251663.78 | 364666.91 | 352201.612 | 433149.506 | 0 |
| DCTN2 | Q13561 | 1034865.6 | 410085.1 | 1193979 | 578087.94 | 0 |
| DCTN2 | Q13561-2 | 76807.21 | 73859.664 | 74396.95 | 182830.538 | 0 |
| DCTN3 | O75935-3 | 0 | 0 | 0 | 0 | 0 |
| DCTN4 | Q9UJW0-3 | 339255.62 | 225344.97 | 585092.56 | 198742.1 | 0 |
| DCTN4 | Q9UJW0-2 | 0 | 39681.22 | 42306.54 | 0 | 0 |
| DCTN5 | Q9BTE1-2 | 0 | 0 | 0 | 0 | 0 |
| DCTN6 | O00399 | 0 | 107404.49 | 0 | 93481.73 | 0 |
| DCTPP1 | Q9H773 | 0 | 0 | 0 | 0 | 0 |
| DCUN1D1 | Q96GG9 | 0 | 368780.97 | 0 | 288559.53 | 0 |
| DCX | O43602-2 | 0 | 176841.405 | 38333.125 | 110220.766 | 0 |
| DCXR | Q7Z4W1 | 0 | 0 | 0 | 0 | 0 |
| DDAH1 | O94760 | 0 | 184599.78 | 0 | 157504.02 | 0 |
| DDAH2 | O95865 | 8005872.3 | 2961302.514 | 3519310.79 | 3439653.86 | 0 |
| DDB1 | Q16531 | 349776.4 | 236311.527 | 456666.927 | 277108.101 | 0 |
| DDI2 | Q5TDH0-3 | 0 | 101154.57 | 0 | 0 | 0 |
| DDO | Q99489-3 | 0 | 0 | 0 | 0 | 0 |
| DDOST | P39656 | 496733.372 | 310293.997 | 802669.22 | 558051.98 | 0 |
| DDRGK1 | Q96HY6 | 0 | 197834.095 | 224905.784 | 262476.034 | 0 |
| DDT | P30046 | 0 | 236232.77 | 0 | 266043.12 | 0 |

| Gene | ID | s1_11 | s1_12 | s1_13 | s1_14 | s1_15 |
|---|---|---|---|---|---|---|
| DDX1 | Q92499 | 603059.2 | 971974 | 920324.58 | 1217393.97 | 0 |
| DDX10 | Q13206 | 0 | 0 | 0 | 0 | 0 |
| DDX17 | Q92841 | 1364967.77 | 639090.44 | 2254854.46 | 1193395.21 | 0 |
| DDX18 | Q9NVP1 | 0 | 202247.1 | 0 | 100142.72 | 0 |
| DDX19A | Q9NUU7 | 615569.56 | 274794.856 | 0 | 307360.44 | 0 |
| DDX19B | Q9UMR2 | 618886.9 | 218980.066 | 0 | 361078.53 | 0 |
| DDX20 | Q9UHI6 | 0 | 0 | 0 | 0 | 0 |
| DDX21 | Q9NR30-2 | 115111.46 | 445102.31 | 294291.18 | 320390.01 | 0 |
| DDX23 | Q9BUQ8 | 63142.227 | 128532.657 | 63700.21 | 34282.63 | 0 |
| DDX24 | Q9GZR7-2 | 0 | 0 | 0 | 0 | 0 |
| DDX27 | Q96GQ7 | 80791.29 | 83511.28 | 98888.46 | 0 | 0 |
| DDX31 | Q9H8H2 | 0 | 0 | 0 | 0 | 0 |
| DDX31 | Q9H8H2-2 | 0 | 0 | 0 | 0 | 0 |
| DDX39A | O00148 | 1310274 | 1163554.11 | 2445993.855 | 1024654.59 | 0 |
| DDX39B | Q13838-2 | 1504633.8 | 1832064.45 | 2447471.466 | 1681519.31 | 0 |
| DDX3X | O00571 | 623305.67 | 417108.985 | 854781.25 | 584078.34 | 0 |
| DDX3Y | O15523 | 506465.73 | 289619.684 | 619323.75 | 388922.07 | 0 |
| DDX41 | Q9UJV9 | 0 | 0 | 0 | 0 | 0 |
| DDX42 | Q86XP3 | 122747.82 | 271192.176 | 307938.042 | 286856.39 | 0 |
| DDX42 | Q86XP3-2 | 0 | 0 | 0 | 31913.674 | 0 |
| DDX46 | Q7L014 | 102028.766 | 195959.758 | 307190 | 220793.95 | 0 |
| DDX47 | Q9H0S4-2 | 0 | 71005.47 | 0 | 63075.992 | 0 |
| DDX5 | P17844 | 168941.12 | 602066.586 | 849436.29 | 568838.39 | 0 |
| DDX50 | Q9BQ39 | 72237.945 | 102920.43 | 0 | 0 | 0 |
| DDX52 | Q9Y2R4 | 0 | 0 | 0 | 1080603.1 | 0 |
| DDX54 | Q8TDD1-2 | 0 | 0 | 0 | 0 | 0 |
| DDX56 | Q9NY93-2 | 0 | 0 | 0 | 0 | 0 |
| DDX6 | P26196 | 349966.34 | 389823.725 | 821466.216 | 408994.23 | 0 |
| DECR1 | Q16698-2 | 635647.9 | 289593.567 | 491780.674 | 395569.91 | 0 |
| DEFA1 | P59665 | 0 | 0 | 0 | 0 | 0 |
| DEFA4 | P12838 | 0 | 0 | 0 | 0 | 0 |
| DEGS1 | O15121 | 0 | 0 | 0 | 0 | 0 |
| DEK | P35659 | 30692.104 | 191633.48 | 479551.72 | 0 | 0 |
| DENND10 | Q8TCE6 | 0 | 0 | 0 | 0 | 0 |
| DENND2A | Q9ULE3-2 | 0 | 0 | 0 | 0 | 0 |
| DENND4C | Q5VZ89-3 | 0 | 0 | 0 | 0 | 0 |
| DENR | O43583 | 51279.023 | 350338.71 | 55020.92 | 258756.626 | 0 |
| DEPDC5 | O75140-1 | 0 | 0 | 0 | 0 | 0 |
| DEPTOR | Q8TB45 | 0 | 0 | 0 | 0 | 0 |
| DERA | Q9Y315 | 0 | 196202.88 | 190869.7 | 118734.016 | 0 |
| DERL1 | Q9BUN8-2 | 0 | 0 | 0 | 0 | 0 |
| DERL2 | Q9GZP9 | 0 | 0 | 95943.86 | 0 | 0 |
| DES | P17661 | 390172.14 | 517137.44 | 868890.7 | 794616.026 | 461440.1 |

| Gene | ID | s1_11 | s1_12 | s1_13 | s1_14 | s1_15 |
|---|---|---|---|---|---|---|
| DESI2 | Q9BSY9 | 0 | 0 | 0 | 0 | 0 |
| DFFA | O00273 | 315949.6 | 135454.19 | 263954.78 | 150267.55 | 0 |
| DFFB | O76075-2 | 0 | 0 | 0 | 0 | 0 |
| DGAT1 | O75907 | 0 | 0 | 22867.012 | 0 | 0 |
| DGKA | P23743 | 0 | 0 | 0 | 0 | 0 |
| DGLUCY | Q7Z3D6-2 | 0 | 0 | 0 | 0 | 0 |
| DGUOK | Q16854-2 | 0 | 0 | 0 | 0 | 0 |
| DHCR24 | Q15392-2 | 0 | 0 | 0 | 0 | 0 |
| DHCR7 | Q9UBM7 | 0 | 0 | 72862.04 | 0 | 0 |
| DHFR | P00374-2 | 549465.9 | 0 | 97597.88 | 0 | 0 |
| DHPS | P49366-2 | 0 | 0 | 0 | 0 | 0 |
| DHRS1 | Q96LJ7 | 0 | 0 | 0 | 103194.24 | 0 |
| DHRS11 | Q6UWP2 | 0 | 0 | 0 | 0 | 0 |
| DHRS4L2 | Q6PKH6-2 | 0 | 0 | 0 | 0 | 0 |
| DHRS7 | Q9Y394-2 | 34954.832 | 217431.42 | 27151.393 | 149723.03 | 0 |
| DHRS7B | Q6IAN0 | 0 | 0 | 0 | 0 | 0 |
| DHRS7C | A6NNS2-2 | 46313.41 | 0 | 0 | 0 | 0 |
| DHTKD1 | Q96HY7 | 0 | 76329.68 | 0 | 113934.98 | 0 |
| DHX15 | O43143 | 1163816.76 | 871616.667 | 1402701.766 | 1005180.4 | 0 |
| DHX16 | O60231 | 0 | 142038.83 | 0 | 0 | 0 |
| DHX29 | Q7Z478 | 0 | 0 | 0 | 0 | 0 |
| DHX30 | Q7L2E3-2 | 0 | 82634.75 | 0 | 55414.223 | 0 |
| DHX36 | Q9H2U1-3 | 0 | 98405.625 | 0 | 0 | 0 |
| DHX38 | Q92620 | 0 | 87847.542 | 134484.94 | 87096.42 | 0 |
| DHX40 | Q8IX18-2 | 0 | 0 | 0 | 0 | 0 |
| DHX57 | Q6P158 | 0 | 0 | 0 | 0 | 0 |
| DHX8 | Q14562 | 0 | 0 | 0 | 0 | 0 |
| DHX9 | Q08211 | 626046.52 | 948590.67 | 1571052.39 | 1077245.4 | 0 |
| DIABLO | Q9NR28-2 | 0 | 0 | 0 | 0 | 0 |
| DIAPH1 | O60610-2 | 0 | 84359.695 | 0 | 99428.41 | 0 |
| DIAPH3 | Q9NSV4-2 | 0 | 0 | 0 | 0 | 0 |
| DICER1 | Q9UPY3 | 0 | 0 | 0 | 0 | 0 |
| DIDO1 | Q9BTC0 | 0 | 38975.176 | 48060.203 | 0 | 0 |
| DIMT1 | Q9UNQ2 | 0 | 0 | 0 | 0 | 0 |
| DIP2A | Q14689-5 | 0 | 0 | 0 | 0 | 0 |
| DIP2B | Q9P265 | 0 | 82285.305 | 0 | 0 | 0 |
| DIP2C | Q9Y2E4 | 0 | 0 | 0 | 0 | 0 |
| DIS3 | Q9Y2L1 | 0 | 182928.88 | 0 | 165836.3 | 0 |
| DIS3 | Q9Y2L1-2 | 0 | 0 | 0 | 0 | 0 |
| DIS3L2 | Q8IYB7-2 | 0 | 0 | 0 | 0 | 0 |
| DKC1 | O60832 | 65216.68 | 182288.23 | 231735.22 | 168277.98 | 0 |
| DKC1 | O60832-2 | 0 | 0 | 0 | 0 | 0 |
| DLAT | P10515 | 97866.717 | 301064.54 | 360384.519 | 321772.146 | 0 |

| Gene | ID | s1_11 | s1_12 | s1_13 | s1_14 | s1_15 |
| --- | --- | --- | --- | --- | --- | --- |
| DLD | P09622 | 466243.1 | 579496.9 | 776771.8 | 606803.94 | 0 |
| DLD | P09622-3 | 52910.637 | 59456.727 | 81393.24 | 73459.53 | 0 |
| DLD | P09622-2 | 0 | 0 | 0 | 35034.332 | 0 |
| DLG1 | Q12959-2 | 0 | 164373.19 | 165800.53 | 119116.15 | 0 |
| DLG1 | Q12959-3 | 0 | 164373.19 | 165800.53 | 119116.15 | 0 |
| DLG3 | Q92796-2 | 199428.14 | 0 | 0 | 0 | 0 |
| DLGAP4 | Q9Y2H0-1 | 0 | 38631.93 | 0 | 68152.695 | 0 |
| DLST | P36957 | 266726.1 | 318883.977 | 651665.2 | 408224.7 | 0 |
| DLST | P36957-2 | 0 | 0 | 0 | 0 | 0 |
| DMAC1 | Q96GE9-2 | 0 | 0 | 0 | 0 | 0 |
| DMAC2L | Q99766 | 0 | 0 | 0 | 0 | 0 |
| DMAP1 | Q9NPF5 | 42972.21 | 45329.05 | 0 | 66997.18 | 0 |
| DMD | P11532-11 | 54305.15 | 0 | 0 | 0 | 0 |
| DMD | P11532 | 0 | 0 | 0 | 0 | 0 |
| DMKN | Q6E0U4-16 | 0 | 0 | 0 | 0 | 0 |
| DMPK | Q09013-11 | 0 | 0 | 0 | 0 | 0 |
| DMTN | Q08495-2 | 0 | 0 | 0 | 0 | 0 |
| DNAAF5 | Q86Y56 | 0 | 131089.42 | 0 | 0 | 0 |
| DNAJA1 | P31689 | 324881.51 | 310093.69 | 268872.68 | 296532.206 | 0 |
| DNAJA2 | O60884 | 314019.72 | 601765.384 | 431481.665 | 691691.75 | 0 |
| DNAJA3 | Q96EY1 | 0 | 31492.418 | 0 | 0 | 0 |
| DNAJA3 | Q96EY1-2 | 0 | 31482.207 | 0 | 0 | 0 |
| DNAJA4 | Q8WW22-2 | 0 | 0 | 0 | 0 | 0 |
| DNAJB1 | P25685 | 0 | 120639.81 | 183800.86 | 0 | 0 |
| DNAJB1 | P25685-2 | 0 | 0 | 0 | 0 | 0 |
| DNAJB11 | Q9UBS4 | 0 | 61073.625 | 38242.547 | 136550.992 | 0 |
| DNAJB2 | P25686-2 | 0 | 0 | 0 | 0 | 0 |
| DNAJB4 | Q9UDY4 | 0 | 0 | 0 | 0 | 0 |
| DNAJB5 | O75953-4 | 0 | 0 | 0 | 0 | 0 |
| DNAJB6 | O75190-3 | 0 | 0 | 0 | 115779.48 | 0 |
| DNAJB6 | O75190 | 0 | 41749.6 | 45649.207 | 0 | 0 |
| DNAJC10 | Q8IXB1 | 0 | 196236.18 | 179074.573 | 200397.84 | 0 |
| DNAJC10 | Q8IXB1-2 | 0 | 0 | 0 | 0 | 0 |
| DNAJC11 | Q9NVH1-3 | 23760.99 | 42155.133 | 51934.375 | 27749.377 | 0 |
| DNAJC11 | Q9NVH1-2 | 42407.836 | 0 | 15188.988 | 0 | 0 |
| DNAJC13 | O75165 | 0 | 0 | 13186.413 | 84733.06 | 0 |
| DNAJC14 | Q6Y2X3 | 0 | 0 | 0 | 0 | 0 |
| DNAJC16 | Q9Y2G8 | 0 | 0 | 0 | 0 | 0 |
| DNAJC17 | Q9NVM6 | 364378.22 | 172075.62 | 294809.44 | 179707.39 | 0 |
| DNAJC19 | Q96DA6 | 0 | 0 | 0 | 0 | 0 |
| DNAJC2 | Q99543 | 0 | 0 | 0 | 0 | 0 |
| DNAJC3 | Q13217 | 0 | 130670.375 | 0 | 175801.75 | 0 |
| DNAJC5 | Q9H3Z4 | 0 | 85751.89 | 0 | 0 | 0 |

| Gene | ID | s1_11 | s1_12 | s1_13 | s1_14 | s1_15 |
|---|---|---|---|---|---|---|
| DNAJC7 | Q99615 | 165270.52 | 212989.67 | 0 | 188820.08 | 0 |
| DNAJC8 | O75937 | 709178.94 | 541078.94 | 0 | 503860.25 | 0 |
| DNAJC9 | Q8WXX5 | 498021.6 | 690112.864 | 408294.276 | 619517.162 | 0 |
| DNASE1L1 | P49184 | 0 | 0 | 0 | 0 | 0 |
| DNM1 | Q05193-3 | 0 | 253491.034 | 390297.896 | 202091.45 | 0 |
| DNM1L | O00429-6 | 0 | 291218.12 | 136981.69 | 247767.62 | 0 |
| DNM1L | O00429-2 | 22103.918 | 40488.26 | 49576.94 | 33262.92 | 0 |
| DNM2 | P50570-2 | 81011.445 | 237080.825 | 264086.74 | 277324.267 | 0 |
| DNM2 | P50570-3 | 0 | 158595.84 | 170269.97 | 202719.69 | 0 |
| DNMBP | Q6XZF7 | 12678.518 | 0 | 0 | 0 | 0 |
| DNMT1 | P26358-2 | 0 | 209915.305 | 37943.31 | 116839.43 | 0 |
| DNMT3A | Q9Y6K1 | 0 | 124313.73 | 146714.77 | 0 | 0 |
| DNPEP | Q9ULA0 | 0 | 0 | 0 | 0 | 0 |
| DNPH1 | O43598 | 0 | 67171.49 | 0 | 83159.52 | 0 |
| DNTTIP1 | Q9H147 | 0 | 42341.953 | 0 | 0 | 0 |
| DNTTIP2 | Q5QJE6 | 42433.895 | 81779.776 | 0 | 79266.84 | 0 |
| DOCK1 | Q14185 | 0 | 116997.34 | 132694.02 | 130187.36 | 0 |
| DOCK7 | Q96N67-3 | 0 | 1844355.5 | 0 | 3886011.5 | 0 |
| DOCK7 | Q96N67-2 | 0 | 0 | 0 | 0 | 0 |
| DOCK9 | Q9BZ29-3 | 0 | 0 | 0 | 0 | 0 |
| DOLPP1 | Q86YN1 | 0 | 0 | 0 | 0 | 0 |
| DPAGT1 | Q9H3H5-2 | 0 | 0 | 0 | 0 | 0 |
| DPF2 | Q92785 | 489285.81 | 386805.46 | 281690.06 | 434986.704 | 0 |
| DPH5 | Q9H2P9-2 | 0 | 94319.62 | 0 | 91284.27 | 0 |
| DPH6 | Q7L8W6 | 0 | 0 | 0 | 0 | 0 |
| DPM1 | O60762 | 0 | 34878.707 | 0 | 115680.62 | 0 |
| DPP3 | Q9NY33 | 279415.44 | 138496.48 | 169147.2 | 129919.17 | 0 |
| DPP4 | P27487 | 0 | 0 | 0 | 0 | 0 |
| DPP7 | Q9UHL4 | 0 | 0 | 0 | 0 | 0 |
| DPP9 | Q86TI2-2 | 0 | 0 | 0 | 0 | 0 |
| DPT | Q07507 | 39471.883 | 0 | 0 | 0 | 0 |
| DPY19L1 | Q2PZI1 | 0 | 0 | 39230.758 | 0 | 0 |
| DPY19L3 | Q6ZPD9 | 0 | 0 | 17727.53 | 0 | 0 |
| DPY19L4 | Q7Z388 | 0 | 0 | 0 | 0 | 0 |
| DPY30 | Q9C005 | 0 | 122469.643 | 48256.57 | 50540.48 | 0 |
| DPYD | Q12882 | 0 | 0 | 0 | 0 | 0 |
| DPYS | Q14117 | 0 | 0 | 0 | 0 | 0 |
| DPYSL2 | Q16555 | 1825042.05 | 1966148.4 | 1696434.32 | 1791350.3 | 0 |
| DPYSL3 | Q14195-2 | 729869.24 | 596760.54 | 1064907.272 | 701713.094 | 0 |
| DPYSL4 | O14531 | 481649.63 | 187557.183 | 29761.252 | 223945.63 | 0 |
| DPYSL5 | Q9BPU6 | 345658.5 | 234190.514 | 137088.204 | 184936.4 | 0 |
| DR1 | Q01658 | 0 | 251966.47 | 0 | 0 | 0 |
| DRAP1 | Q14919-2 | 0 | 104689.36 | 0 | 89534.32 | 0 |

| Gene | ID | s1_11 | s1_12 | s1_13 | s1_14 | s1_15 |
|---|---|---|---|---|---|---|
| DRG1 | Q9Y295 | 0 | 178877.14 | 299459.4 | 223875.53 | 0 |
| DRG2 | P55039 | 0 | 193577.67 | 0 | 0 | 0 |
| DSC1 | Q08554-2 | 201929.28 | 0 | 0 | 0 | 0 |
| DSC2 | Q02487-2 | 0 | 0 | 0 | 0 | 0 |
| DSC3 | Q14574-2 | 0 | 0 | 0 | 0 | 0 |
| DSG1 | Q02413 | 661442.25 | 0 | 0 | 0 | 51616.266 |
| DSG2 | Q14126 | 0 | 18204.992 | 14081.429 | 0 | 0 |
| DSG3 | P32926 | 0 | 0 | 0 | 0 | 0 |
| DSP | P15924 | 272629.73 | 35914.344 | 0 | 116450.927 | 266105.106 |
| DSPP | Q9NZW4 | 0 | 0 | 0 | 0 | 0 |
| DST | Q03001 | 0 | 0 | 0 | 0 | 0 |
| DSTN | P60981 | 135620.4 | 626809.266 | 483178.87 | 612438.2 | 0 |
| DSTN | P60981-2 | 0 | 0 | 0 | 0 | 0 |
| DTD1 | Q8TEA8 | 0 | 171571.58 | 0 | 102899.67 | 0 |
| DTD2 | Q96FN9 | 0 | 0 | 0 | 0 | 0 |
| DTNA | Q9Y4J8-12 | 0 | 0 | 0 | 0 | 0 |
| DTNA | Q9Y4J8-13 | 0 | 0 | 0 | 0 | 0 |
| DTNA | Q9Y4J8 | 0 | 0 | 0 | 0 | 0 |
| DTYMK | P23919-2 | 0 | 44010.24 | 0 | 0 | 0 |
| DUPD1 | Q68J44 | 0 | 0 | 0 | 0 | 0 |
| DUS2 | Q9NX74 | 0 | 0 | 0 | 0 | 0 |
| DUSP12 | Q9UNI6 | 85259.2 | 81448.08 | 0 | 78700.305 | 0 |
| DUSP23 | Q9BVJ7 | 0 | 0 | 0 | 0 | 0 |
| DUSP27 | Q5VZP5 | 0 | 0 | 0 | 0 | 0 |
| DUSP28 | Q4G0W2 | 0 | 0 | 0 | 0 | 0 |
| DUSP3 | P51452 | 0 | 0 | 0 | 0 | 0 |
| DUSP8 | Q13202 | 0 | 0 | 0 | 0 | 0 |
| DUT | P33316 | 1524268 | 444043.12 | 715114.9 | 572362.75 | 0 |
| DUT | P33316-2 | 99831.32 | 78777.81 | 76944.13 | 0 | 0 |
| DVL2 | O14641 | 61296.453 | 0 | 0 | 0 | 0 |
| DYNC1H1 | Q14204 | 333241.15 | 464326.33 | 597321.967 | 523593.265 | 0 |
| DYNC1I1 | O14576-2 | 0 | 0 | 0 | 0 | 0 |
| DYNC1I2 | Q13409-2 | 586627.842 | 498919.89 | 317495.3 | 403885.535 | 0 |
| DYNC1I2 | Q13409 | 0 | 0 | 0 | 0 | 0 |
| DYNC1LI1 | Q9Y6G9 | 201337.58 | 57073.617 | 0 | 92465.47 | 0 |
| DYNC1LI2 | O43237 | 0 | 125173.766 | 418004.78 | 123992.19 | 0 |
| DYNC2H1 | Q8NCM8-2 | 0 | 0 | 0 | 0 | 0 |
| DYNLL1 | P63167 | 0 | 110844.048 | 53399.524 | 159638.565 | 0 |
| DYNLL2 | Q96FJ2 | 0 | 0 | 0 | 0 | 0 |
| DYNLRB1 | Q9NP97 | 218133.06 | 289472.09 | 299232.82 | 316722.823 | 0 |
| DYNLT1 | P63172 | 0 | 0 | 0 | 0 | 0 |
| DYSF | O75923-2 | 51913.156 | 77531.98 | 0 | 0 | 0 |
| EARS2 | Q5JPH6-2 | 0 | 0 | 0 | 0 | 0 |

| Gene | ID | s1_11 | s1_12 | s1_13 | s1_14 | s1_15 |
|---|---|---|---|---|---|---|
| EBF1 | Q9UH73 | 66686.484 | 120267.192 | 113206.424 | 153346.29 | 0 |
| EBF2 | Q9HAK2 | 61036.81 | 177224.92 | 71341.89 | 201584.044 | 0 |
| EBF3 | Q9H4W6-2 | 161425.98 | 143159.789 | 300209.84 | 261065.51 | 0 |
| EBF3 | Q9H4W6 | 84506.43 | 112604.08 | 90208.24 | 132518.97 | 0 |
| EBNA1BP2 | Q99848 | 0 | 0 | 0 | 0 | 0 |
| EBP | Q15125 | 0 | 0 | 0 | 0 | 0 |
| ECE1 | P42892 | 0 | 0 | 0 | 0 | 0 |
| ECH1 | Q13011 | 1024758.717 | 589495.25 | 1636640.76 | 758234.584 | 623904.8 |
| ECHDC1 | Q9NTX5-2 | 0 | 0 | 0 | 0 | 0 |
| ECHDC2 | Q86YB7 | 0 | 0 | 0 | 0 | 0 |
| ECHDC3 | Q96DC8 | 0 | 0 | 0 | 0 | 0 |
| ECHS1 | P30084 | 807887.47 | 325420.393 | 698946.125 | 331764.772 | 0 |
| ECI1 | P42126 | 377621.38 | 256125.61 | 354586.34 | 227471.62 | 0 |
| ECI1 | P42126-2 | 0 | 53912.7 | 54267.895 | 86603.97 | 0 |
| ECI2 | O75521-2 | 0 | 103249.46 | 0 | 99762.414 | 0 |
| ECM1 | Q16610-4 | 0 | 0 | 0 | 0 | 0 |
| ECM2 | O94769 | 0 | 0 | 0 | 0 | 0 |
| ECPAS | Q5VYK3 | 0 | 136123.95 | 0 | 86920.16 | 0 |
| ECSIT | Q9BQ95 | 0 | 0 | 0 | 0 | 0 |
| EDC3 | Q96F86 | 0 | 34820.137 | 0 | 0 | 0 |
| EDC4 | Q6P2E9 | 0 | 94718.577 | 103502.46 | 222066.3 | 0 |
| EDF1 | O60869-2 | 0 | 0 | 0 | 0 | 0 |
| EDIL3 | O43854-2 | 0 | 0 | 0 | 0 | 0 |
| EEA1 | Q15075 | 0 | 0 | 0 | 0 | 0 |
| EEF1A1 | P68104 | 4739367.25 | 4003935.3 | 5566505.17 | 4503776.74 | 83749.738 |
| EEF1A1P5 | Q5VTE0 | 4173081 | 2793615.2 | 4727674 | 3194871.8 | 0 |
| EEF1A2 | Q05639 | 9386281.88 | 4090040.39 | 9113282.7 | 5864297.62 | 0 |
| EEF1AKMT2 | Q5JPI9 | 0 | 0 | 0 | 0 | 0 |
| EEF1AKNMT | Q8N6R0-3 | 0 | 0 | 0 | 0 | 0 |
| EEF1B2 | P24534 | 109231.99 | 406985.44 | 0 | 365254.06 | 0 |
| EEF1D | P29692 | 604348.65 | 135219.05 | 18246.28 | 229828.55 | 0 |
| EEF1D | P29692-3 | 484650.03 | 162278 | 0 | 117759.09 | 0 |
| EEF1D | P29692-2 | 0 | 63915.332 | 37292.664 | 0 | 0 |
| EEF1E1 | O43324 | 183436.75 | 299677.868 | 392151.88 | 283010.12 | 0 |
| EEF1G | P26641 | 0 | 743065.42 | 187513.91 | 633963.39 | 0 |
| EEF2 | P13639 | 1002756.26 | 1870624.713 | 2355319.032 | 1748640.6 | 0 |
| EEFSEC | P57772 | 0 | 52222.853 | 137233.553 | 64797.95 | 0 |
| EFEMP1 | Q12805-2 | 0 | 105147.445 | 18417.412 | 175500.547 | 0 |
| EFEMP2 | O95967 | 0 | 31075.586 | 78349.631 | 111742.426 | 0 |
| EFHD1 | Q9BUP0 | 0 | 0 | 0 | 0 | 0 |
| EFHD2 | Q96C19 | 0 | 59532.336 | 0 | 0 | 0 |
| EFL1 | Q7Z2Z2 | 0 | 0 | 0 | 70090.3 | 0 |
| EFNB1 | P98172 | 0 | 0 | 0 | 0 | 0 |

| Gene | ID | s1_11 | s1_12 | s1_13 | s1_14 | s1_15 |
| --- | --- | --- | --- | --- | --- | --- |
| EFR3A | Q14156-2 | 0 | 0 | 0 | 0 | 0 |
| EFTUD2 | Q15029 | 722807.75 | 852823.56 | 875421.06 | 773856.4 | 0 |
| EFTUD2 | Q15029-2 | 57211.082 | 58531.83 | 142255.141 | 119289.54 | 0 |
| EGFL7 | Q9UHF1 | 0 | 0 | 0 | 0 | 0 |
| EGFLAM | Q63HQ2-2 | 0 | 0 | 0 | 0 | 0 |
| EGFR | P00533 | 0 | 83754.24 | 0 | 45260.684 | 0 |
| EGFR | P00533-3 | 0 | 0 | 0 | 0 | 0 |
| EGLN1 | Q9GZT9-2 | 0 | 0 | 0 | 0 | 0 |
| EHBP1 | Q8NDI1-2 | 0 | 0 | 0 | 0 | 0 |
| EHBP1L1 | Q8N3D4 | 0 | 0 | 0 | 0 | 0 |
| EHD1 | Q9H4M9 | 447384.66 | 305268.71 | 364065.607 | 297676.6 | 0 |
| EHD2 | Q9NZN4 | 0 | 0 | 0 | 58122.03 | 0 |
| EHD2 | Q9NZN4-2 | 0 | 0 | 0 | 0 | 0 |
| EHD4 | Q9H223 | 0 | 0 | 0 | 0 | 0 |
| EHMT1 | Q9H9B1 | 69823.78 | 139100.803 | 50163.754 | 167262.024 | 0 |
| EHMT2 | Q96KQ7 | 0 | 252024.36 | 271910.4 | 357900.94 | 0 |
| EHMT2 | Q96KQ7-2 | 69392.33 | 72535.95 | 84822.8 | 0 | 0 |
| EI24 | O14681 | 0 | 0 | 0 | 0 | 0 |
| EIF1 | P41567 | 0 | 181449.34 | 197901.95 | 124338.44 | 0 |
| EIF1AX | P47813 | 42786.555 | 230437.47 | 38799.17 | 229729.36 | 0 |
| EIF1B | O60739 | 0 | 105877.6 | 0 | 103260.19 | 0 |
| EIF2A | Q9BY44-3 | 0 | 0 | 0 | 90093.85 | 0 |
| EIF2AK2 | P19525 | 206597.48 | 195495.64 | 351126.818 | 184119.5 | 0 |
| EIF2AK4 | Q9P2K8-2 | 0 | 0 | 0 | 0 | 0 |
| EIF2B1 | Q14232 | 311605.1 | 210207.9 | 258031.08 | 222763.58 | 0 |
| EIF2B2 | P49770 | 0 | 0 | 829162.1 | 0 | 0 |
| EIF2B3 | Q9NR50-2 | 0 | 127448.6 | 0 | 125650.016 | 0 |
| EIF2B4 | Q9UI10 | 0 | 0 | 0 | 0 | 0 |
| EIF2B5 | Q13144 | 0 | 0 | 0 | 0 | 0 |
| EIF2D | P41214-2 | 0 | 206229.94 | 0 | 0 | 0 |
| EIF2S1 | P05198 | 689467.25 | 446820.344 | 453212.556 | 423810.34 | 0 |
| EIF2S2 | P20042 | 161110.8 | 163128.02 | 188759.55 | 169035.38 | 0 |
| EIF2S3 | P41091 | 546172 | 486052.675 | 746862.426 | 526170.58 | 0 |
| EIF3A | Q14152 | 97004 | 448763.134 | 604094.722 | 542121.174 | 0 |
| EIF3B | P55884-2 | 465779.6 | 264133.96 | 454992.357 | 395687.389 | 0 |
| EIF3CL | B5ME19 | 0 | 269503.472 | 348701.236 | 221290.666 | 0 |
| EIF3D | O15371-3 | 74710.27 | 313789.786 | 381780.21 | 267960.037 | 0 |
| EIF3D | O15371-2 | 0 | 88696.96 | 22395.268 | 37224.65 | 0 |
| EIF3E | P60228 | 0 | 155240.28 | 0 | 120549.516 | 0 |
| EIF3F | O00303 | 297446.985 | 185356.231 | 376619.533 | 181481.91 | 0 |
| EIF3G | O75821 | 51063.35 | 212030.453 | 42804.785 | 210218.64 | 0 |
| EIF3H | O15372 | 87305.05 | 701473.17 | 378783.29 | 494633.636 | 0 |
| EIF3I | Q13347 | 350961.627 | 389048.78 | 306992.01 | 325902.213 | 0 |

| Gene | ID | s1_11 | s1_12 | s1_13 | s1_14 | s1_15 |
|---|---|---|---|---|---|---|
| EIF3J | O75822-3 | 318170.225 | 143097.51 | 332908.423 | 90057.45 | 0 |
| EIF3K | Q9UBQ5 | 479115.5 | 279213.3 | 285131.1 | 261817.84 | 0 |
| EIF3K | Q9UBQ5-2 | 0 | 0 | 0 | 0 | 0 |
| EIF3L | Q9Y262-2 | 0 | 143572.24 | 274112.656 | 180091.04 | 0 |
| EIF3M | Q7L2H7 | 327765.84 | 408055.2 | 452819.772 | 436141.188 | 0 |
| EIF4A1 | P60842 | 1601199.33 | 2437979.63 | 1982344.376 | 2284558.622 | 0 |
| EIF4A2 | Q14240-2 | 836697.3 | 1635780.08 | 1214325 | 1568755.1 | 0 |
| EIF4A3 | P38919 | 418678.388 | 1027121.84 | 532967.89 | 405673.921 | 0 |
| EIF4B | P23588-2 | 141520.22 | 146193.81 | 80691.55 | 129812.88 | 0 |
| EIF4B | P23588 | 0 | 0 | 0 | 0 | 0 |
| EIF4E | P06730-2 | 0 | 0 | 0 | 72579.99 | 0 |
| EIF4E2 | O60573-2 | 0 | 0 | 0 | 0 | 0 |
| EIF4ENIF1 | Q9NRA8-3 | 0 | 0 | 0 | 0 | 0 |
| EIF4ENIF1 | Q9NRA8-2 | 0 | 0 | 0 | 0 | 0 |
| EIF4G1 | Q04637-3 | 51078.95 | 180624.718 | 204057.935 | 138905.303 | 0 |
| EIF4G1 | Q04637 | 51078.95 | 38321.78 | 0 | 39005.273 | 0 |
| EIF4G2 | P78344 | 60634.785 | 227788.442 | 459412.287 | 311514.272 | 0 |
| EIF4G3 | O43432-3 | 0 | 145616.25 | 45172.043 | 135309.88 | 0 |
| EIF4H | Q15056-2 | 0 | 341262.94 | 268409.72 | 376435.4 | 0 |
| EIF5 | P55010 | 368982.3 | 221199.283 | 322029.935 | 270949.8 | 0 |
| EIF5A | P63241-2 | 1160240.6 | 1288012.8 | 976212.4 | 1142331.6 | 0 |
| EIF5A | P63241 | 65664.86 | 116829.718 | 90928.194 | 117607.94 | 0 |
| EIF5B | O60841 | 0 | 185417.3 | 305864 | 167452.78 | 0 |
| EIF6 | P56537 | 462125.952 | 607446.1 | 411325.814 | 462882.72 | 0 |
| EIPR1 | Q53HC9 | 0 | 0 | 0 | 0 | 0 |
| ELAC2 | Q9BQ52-4 | 0 | 0 | 0 | 0 | 0 |
| ELAC2 | Q9BQ52-2 | 0 | 0 | 0 | 0 | 0 |
| ELANE | P08246 | 0 | 0 | 0 | 0 | 0 |
| ELAVL1 | Q15717 | 572959 | 351008.94 | 612435.6 | 535182.94 | 0 |
| ELAVL1 | Q15717-2 | 74245.11 | 116188.582 | 102348.524 | 152749.35 | 0 |
| ELAVL3 | Q14576-2 | 0 | 0 | 0 | 0 | 0 |
| ELAVL4 | P26378-4 | 0 | 0 | 0 | 0 | 0 |
| ELL2 | O00472-2 | 0 | 0 | 0 | 0 | 0 |
| ELMO1 | Q92556 | 0 | 0 | 0 | 0 | 0 |
| ELMO2 | Q96JJ3-3 | 0 | 74615.46 | 15475.702 | 124791.26 | 0 |
| ELMOD2 | Q8IZ81 | 0 | 0 | 0 | 0 | 0 |
| ELN | P15502-10 | 0 | 0 | 55662.516 | 41127.43 | 0 |
| ELOA | Q14241 | 0 | 0 | 0 | 0 | 0 |
| ELOB | Q15370 | 0 | 181566.367 | 52932.32 | 109934.93 | 0 |
| ELOC | Q15369 | 865642.1 | 147515.14 | 809558.06 | 486674.12 | 0 |
| ELOVL1 | Q9BW60-2 | 0 | 0 | 0 | 0 | 0 |
| ELOVL5 | Q9NYP7-2 | 0 | 0 | 0 | 0 | 0 |
| ELP1 | O95163 | 0 | 111095.92 | 223081.11 | 121681.234 | 0 |

| Gene | ID | s1_11 | s1_12 | s1_13 | s1_14 | s1_15 |
| --- | --- | --- | --- | --- | --- | --- |
| ELP2 | Q6IA86-2 | 0 | 0 | 0 | 0 | 0 |
| ELP3 | Q9H9T3-2 | 0 | 0 | 0 | 0 | 0 |
| ELP4 | Q96EB1-2 | 0 | 0 | 0 | 0 | 0 |
| EMC1 | Q8N766-2 | 0 | 0 | 21673.469 | 0 | 0 |
| EMC10 | Q5UCC4-2 | 0 | 0 | 0 | 0 | 0 |
| EMC2 | Q15006 | 0 | 0 | 44147.566 | 0 | 0 |
| EMC3 | Q9P0I2-2 | 0 | 0 | 22154.76 | 0 | 0 |
| EMC4 | Q5J8M3 | 0 | 0 | 0 | 0 | 0 |
| EMC7 | Q9NPA0 | 0 | 0 | 45524.133 | 0 | 0 |
| EMC8 | O43402 | 0 | 31166.916 | 0 | 0 | 0 |
| EMD | P50402 | 0 | 0 | 106025.14 | 0 | 0 |
| EMG1 | Q92979 | 0 | 0 | 0 | 0 | 0 |
| EMILIN1 | Q9Y6C2 | 229464.376 | 342450.45 | 1461088.49 | 1002925.99 | 0 |
| EMILIN2 | Q9BXX0 | 0 | 0 | 79324.024 | 26519.742 | 0 |
| EMILIN3 | Q9NT22 | 0 | 68256.18 | 418911.53 | 297073.55 | 0 |
| EML1 | O00423 | 0 | 116292.19 | 0 | 174626.11 | 0 |
| EML1 | O00423-3 | 0 | 0 | 0 | 0 | 0 |
| EML2 | O95834-2 | 0 | 0 | 0 | 0 | 0 |
| EML3 | Q32P44-2 | 0 | 0 | 0 | 0 | 0 |
| EML4 | Q9HC35 | 0 | 140159.11 | 298734.3 | 126708.88 | 0 |
| EML4 | Q9HC35-2 | 0 | 26971.705 | 28643.807 | 0 | 0 |
| EMP3 | P54852 | 0 | 0 | 0 | 0 | 0 |
| EMSY | Q7Z589-4 | 0 | 0 | 0 | 0 | 0 |
| ENAH | Q8N8S7-2 | 0 | 92822.266 | 270058.38 | 70214.81 | 0 |
| ENDOD1 | O94919 | 0 | 0 | 0 | 0 | 0 |
| ENDOG | Q14249 | 0 | 0 | 0 | 0 | 0 |
| ENG | P17813-2 | 0 | 0 | 0 | 0 | 0 |
| ENGASE | Q8NFI3 | 0 | 0 | 0 | 0 | 0 |
| ENO1 | P06733 | 56525592.02 | 32155992.11 | 43359276.65 | 26650136.62 | 4187220.59 |
| ENO2 | P09104 | 16897224 | 14664693 | 21596274 | 9856153 | 3916286.8 |
| ENO2 | P09104-2 | 640745.25 | 629775.14 | 621547.3 | 1164757.8 | 209886.96 |
| ENO3 | P13929 | 7668435.66 | 4582126.45 | 8881573.7 | 2988109.37 | 2250838.12 |
| ENOPH1 | Q9UHY7 | 502731.88 | 228113.7 | 173317.78 | 191651.88 | 0 |
| ENOPH1 | Q9UHY7-2 | 0 | 0 | 0 | 0 | 0 |
| ENOSF1 | Q7L5Y1-2 | 0 | 0 | 0 | 0 | 0 |
| ENPEP | Q07075 | 0 | 0 | 0 | 0 | 0 |
| ENPP1 | P22413 | 0 | 0 | 26171.732 | 0 | 0 |
| ENPP2 | Q13822-2 | 0 | 0 | 0 | 0 | 0 |
| ENPP6 | Q6UWR7 | 0 | 129364.57 | 0 | 0 | 0 |
| ENPP7 | Q6UWV6 | 0 | 0 | 0 | 0 | 0 |
| ENSA | O43768-2 | 0 | 0 | 0 | 0 | 0 |
| ENTPD2 | Q9Y5L3-2 | 0 | 0 | 0 | 0 | 0 |
| ENTPD5 | O75356 | 0 | 0 | 0 | 0 | 0 |

| Gene | ID | s1_11 | s1_12 | s1_13 | s1_14 | s1_15 |
|---|---|---|---|---|---|---|
| ENY2 | Q9NPA8-2 | 0 | 0 | 0 | 0 | 0 |
| EOGT | Q5NDL2 | 0 | 0 | 0 | 0 | 0 |
| EOMES | O95936-2 | 0 | 0 | 0 | 0 | 0 |
| EOMES | O95936-4 | 0 | 0 | 0 | 0 | 0 |
| EP300 | Q09472 | 0 | 0 | 0 | 0 | 0 |
| EP400 | Q96L91-2 | 0 | 0 | 0 | 0 | 0 |
| EPB41 | P11171-2 | 360898.56 | 314189.725 | 261034.64 | 267758.22 | 0 |
| EPB41L1 | Q9H4G0-4 | 0 | 167589.05 | 302066.3 | 192486.19 | 0 |
| EPB41L1 | Q9H4G0-2 | 0 | 46501.51 | 55810.855 | 0 | 0 |
| EPB41L2 | O43491 | 962411.08 | 708588.334 | 1650324.41 | 877874.966 | 0 |
| EPB41L2 | O43491-4 | 889089.44 | 553828.6 | 1700898.4 | 619307.06 | 0 |
| EPB41L3 | Q9Y2J2 | 504263.58 | 307113.33 | 499755.098 | 341103.034 | 0 |
| EPB41L3 | Q9Y2J2-2 | 504743.36 | 307082.07 | 500119.117 | 349600.714 | 0 |
| EPB41L3 | Q9Y2J2-4 | 59156.918 | 50523.957 | 47218.36 | 56836.2 | 0 |
| EPB41L5 | Q9HCM4-3 | 0 | 0 | 0 | 0 | 0 |
| EPB42 | P16452-2 | 0 | 0 | 0 | 0 | 0 |
| EPDR1 | Q9UM22-3 | 0 | 0 | 0 | 0 | 0 |
| EPHA2 | P29317 | 0 | 0 | 0 | 0 | 0 |
| EPHA4 | P54764-2 | 0 | 139121.9 | 0 | 148350.61 | 0 |
| EPHA7 | Q15375-2 | 0 | 143968.66 | 0 | 171214.56 | 0 |
| EPHB2 | P29323-2 | 0 | 88933.49 | 0 | 86421.266 | 0 |
| EPHB3 | P54753 | 334188.34 | 0 | 0 | 120501.02 | 0 |
| EPHB4 | P54760 | 334686.78 | 0 | 0 | 121711.484 | 0 |
| EPHX1 | P07099 | 0 | 0 | 39607.855 | 117544.695 | 0 |
| EPHX2 | P34913-2 | 0 | 113010.03 | 0 | 0 | 0 |
| EPM2A | O95278-2 | 0 | 0 | 0 | 0 | 0 |
| EPM2A | O95278-4 | 0 | 0 | 0 | 0 | 0 |
| EPM2AIP1 | Q7L775 | 0 | 213746.58 | 53226.723 | 202065.334 | 0 |
| EPN1 | Q9Y6I3-1 | 0 | 131872.14 | 0 | 211247.17 | 0 |
| EPN1 | Q9Y6I3 | 0 | 72907.73 | 72949.305 | 75381.664 | 0 |
| EPPK1 | P58107 | 105235.325 | 41790.11 | 122188.862 | 258843.147 | 68367.19 |
| EPRS1 | P07814 | 271500.44 | 200828.97 | 304592.88 | 192614.06 | 0 |
| EPS15 | P42566 | 0 | 169621.19 | 0 | 130748.77 | 0 |
| EPS15L1 | Q9UBC2-2 | 0 | 161315.407 | 257166.18 | 175383.3 | 0 |
| EPS8 | Q12929 | 0 | 0 | 0 | 0 | 0 |
| EPYC | Q99645 | 0 | 601330.21 | 894450.686 | 1106128.527 | 0 |
| ERAP1 | Q9NZ08-2 | 0 | 131933.53 | 261572.55 | 116970.8 | 0 |
| ERAP2 | Q6P179 | 0 | 0 | 0 | 0 | 0 |
| ERBB2 | P04626-4 | 0 | 0 | 0 | 0 | 0 |
| ERBB2 | P04626-2 | 0 | 0 | 0 | 0 | 0 |
| ERBIN | Q96RT1-2 | 0 | 0 | 0 | 0 | 0 |
| ERC1 | Q8IUD2-2 | 0 | 129619.445 | 0 | 150506.75 | 0 |
| ERCC2 | P18074 | 0 | 0 | 0 | 0 | 0 |

| Gene | ID | s1_11 | s1_12 | s1_13 | s1_14 | s1_15 |
|---|---|---|---|---|---|---|
| ERCC3 | P19447 | 0 | 84110.13 | 0 | 76479.6 | 0 |
| ERCC4 | Q92889 | 0 | 0 | 0 | 0 | 0 |
| ERF | P50548-2 | 0 | 0 | 0 | 0 | 0 |
| ERG | P11308-5 | 0 | 0 | 0 | 0 | 0 |
| ERG28 | Q9UKR5 | 0 | 0 | 0 | 0 | 0 |
| ERGIC1 | Q969X5-2 | 0 | 0 | 149313.75 | 0 | 0 |
| ERGIC1 | Q969X5 | 0 | 0 | 0 | 0 | 0 |
| ERGIC2 | Q96RQ1 | 0 | 0 | 9345.706 | 0 | 0 |
| ERGIC3 | Q9Y282-2 | 0 | 0 | 0 | 0 | 0 |
| ERH | P84090 | 94459.48 | 326723.523 | 276234.025 | 92521.63 | 0 |
| ERI3 | O43414-2 | 0 | 106328.766 | 111313.09 | 75821.39 | 0 |
| ERLEC1 | Q96DZ1-2 | 0 | 0 | 0 | 0 | 0 |
| ERLIN1 | O75477 | 0 | 254328.735 | 126369.865 | 425060.106 | 0 |
| ERLIN2 | O94905 | 291172.01 | 188213.72 | 136889.017 | 298027.748 | 0 |
| ERMP1 | Q7Z2K6 | 0 | 0 | 34806.56 | 0 | 0 |
| ERO1A | Q96HE7 | 0 | 106572.56 | 163010.7 | 0 | 0 |
| ERP29 | P30040 | 381886.16 | 411792.66 | 199191.95 | 412542.62 | 0 |
| ERP44 | Q9BS26 | 0 | 104542.766 | 0 | 156837.875 | 0 |
| ESD | P10768 | 489622.4 | 369102.794 | 748088.7 | 497130.97 | 0 |
| ESF1 | Q9H501 | 0 | 0 | 0 | 0 | 0 |
| ESS2 | Q96DF8 | 0 | 36348.527 | 0 | 0 | 0 |
| ESYT1 | Q9BSJ8-2 | 213068.86 | 241858.446 | 389405.68 | 290148.82 | 0 |
| ESYT2 | A0FGR8-6 | 0 | 0 | 9809.529 | 0 | 0 |
| ETF1 | P62495-2 | 0 | 376762.786 | 486690.82 | 346297.16 | 0 |
| ETFA | P13804 | 984434.44 | 308278.22 | 861025.06 | 495295.34 | 0 |
| ETFA | P13804-2 | 0 | 0 | 0 | 0 | 0 |
| ETFB | P38117-2 | 0 | 0 | 0 | 0 | 0 |
| ETFDH | Q16134 | 0 | 0 | 0 | 0 | 0 |
| ETFDH | Q16134-3 | 0 | 0 | 0 | 0 | 0 |
| ETHE1 | O95571 | 0 | 75029.1 | 0 | 63748.656 | 0 |
| EVA1B | Q9NVM1 | 0 | 0 | 0 | 0 | 0 |
| EVI5L | Q96CN4-2 | 0 | 0 | 0 | 0 | 0 |
| EVPL | Q92817 | 0 | 0 | 0 | 0 | 0 |
| EWSR1 | Q01844-3 | 144682.19 | 228948.28 | 294352.255 | 202615.69 | 0 |
| EXOC1 | Q9NV70-2 | 0 | 0 | 0 | 0 | 0 |
| EXOC2 | Q96KP1 | 0 | 0 | 106418.47 | 0 | 0 |
| EXOC3 | O60645 | 0 | 0 | 0 | 0 | 0 |
| EXOC4 | Q96A65 | 0 | 0 | 0 | 0 | 0 |
| EXOC5 | O00471 | 0 | 0 | 0 | 0 | 0 |
| EXOC6B | Q9Y2D4 | 0 | 56815.73 | 0 | 42164.32 | 0 |
| EXOC7 | Q9UPT5-1 | 0 | 78471.414 | 0 | 103716.33 | 0 |
| EXOC8 | Q8IYI6 | 0 | 0 | 0 | 0 | 0 |
| EXOG | Q9Y2C4-3 | 0 | 0 | 0 | 0 | 0 |

| Gene | ID | s1_11 | s1_12 | s1_13 | s1_14 | s1_15 |
|---|---|---|---|---|---|---|
| EXOSC1 | Q9Y3B2 | 0 | 0 | 0 | 0 | 0 |
| EXOSC10 | Q01780 | 0 | 143847.225 | 0 | 95064.195 | 0 |
| EXOSC2 | Q13868 | 276809.5 | 178371.03 | 0 | 169280.39 | 0 |
| EXOSC2 | Q13868-2 | 0 | 0 | 27660.02 | 0 | 0 |
| EXOSC3 | Q9NQT5 | 0 | 177430.11 | 0 | 163616.44 | 0 |
| EXOSC4 | Q9NPD3 | 199253.73 | 93400.195 | 153247.31 | 142226.7 | 0 |
| EXOSC5 | Q9NQT4 | 0 | 197076.4 | 0 | 152347.06 | 0 |
| EXOSC6 | Q5RKV6 | 0 | 123165.375 | 0 | 0 | 0 |
| EXOSC7 | Q15024 | 0 | 163713.92 | 0 | 0 | 0 |
| EXOSC8 | Q96B26 | 0 | 161014.06 | 0 | 112679.51 | 0 |
| EXOSC9 | Q06265-2 | 0 | 0 | 0 | 0 | 0 |
| EXPH5 | Q8NEV8-2 | 0 | 0 | 0 | 0 | 0 |
| EXT1 | Q16394 | 0 | 0 | 0 | 0 | 0 |
| EXT2 | Q93063-2 | 0 | 0 | 0 | 0 | 0 |
| EXTL2 | Q9UBQ6 | 0 | 0 | 0 | 0 | 0 |
| EYA3 | Q99504-5 | 0 | 0 | 0 | 0 | 0 |
| EYA3 | Q99504-2 | 0 | 0 | 0 | 0 | 0 |
| EYA4 | O95677-2 | 0 | 0 | 0 | 0 | 0 |
| EZH2 | Q15910-2 | 0 | 0 | 0 | 0 | 0 |
| EZR | P15311 | 1452538.6 | 1209049 | 854136.94 | 1016897.767 | 0 |
| F10 | P00742 | 0 | 0 | 0 | 0 | 0 |
| F13A1 | P00488 | 0 | 159081.02 | 350411.285 | 289109.434 | 0 |
| F2 | P00734 | 0 | 0 | 0 | 0 | 0 |
| F8A1 | P23610 | 0 | 0 | 0 | 0 | 0 |
| FABP1 | P07148 | 0 | 0 | 0 | 0 | 0 |
| FABP3 | P05413 | 0 | 0 | 0 | 32822.574 | 0 |
| FABP4 | P15090 | 0 | 0 | 329295.12 | 100262.22 | 0 |
| FABP5 | Q01469 | 295185.564 | 444657.928 | 52532.168 | 394512.064 | 0 |
| FABP7 | O15540 | 0 | 0 | 0 | 0 | 0 |
| FADD | Q13158 | 0 | 0 | 0 | 0 | 0 |
| FAF1 | Q9UNN5 | 242541.9 | 102249.125 | 0 | 93910.52 | 0 |
| FAF2 | Q96CS3 | 0 | 0 | 25754.271 | 0 | 0 |
| FAH | P16930 | 0 | 209445.62 | 286456.62 | 186477.03 | 0 |
| FAHD1 | Q6P587 | 947802 | 546335.56 | 1045103.44 | 618230.9 | 0 |
| FAHD1 | Q6P587-2 | 0 | 0 | 0 | 0 | 0 |
| FAHD2A | Q96GK7 | 239244.77 | 111021.61 | 0 | 127173.125 | 0 |
| FAHD2B | Q6P2I3 | 240084.64 | 113114.055 | 0 | 127545.336 | 0 |
| FAM107B | Q9H098 | 0 | 0 | 0 | 0 | 0 |
| FAM114A1 | Q8IWE2 | 0 | 107289 | 281858.9 | 143239.52 | 0 |
| FAM114A1 | Q8IWE2-2 | 0 | 0 | 43332.52 | 0 | 0 |
| FAM114A2 | Q9NRY5 | 0 | 133674.72 | 0 | 121376.39 | 0 |
| FAM118B | Q9BPY3 | 0 | 0 | 0 | 0 | 0 |
| FAM120A | Q9NZB2-4 | 0 | 0 | 0 | 0 | 0 |

| Gene | ID | s1_11 | s1_12 | s1_13 | s1_14 | s1_15 |
|---|---|---|---|---|---|---|
| FAM120C | Q9NX05 | 0 | 0 | 0 | 0 | 0 |
| FAM126A | Q9BYI3-3 | 0 | 0 | 0 | 0 | 0 |
| FAM160B1 | Q5W0V3-2 | 0 | 0 | 0 | 0 | 0 |
| FAM162A | Q96A26 | 0 | 0 | 0 | 0 | 0 |
| FAM168A | Q92567-2 | 0 | 0 | 0 | 0 | 0 |
| FAM168B | A1KXE4-2 | 0 | 0 | 0 | 0 | 0 |
| FAM169A | Q9Y6X4 | 0 | 97419.58 | 0 | 0 | 0 |
| FAM171A1 | Q5VUB5 | 0 | 0 | 0 | 0 | 0 |
| FAM171A2 | A8MVW0 | 0 | 0 | 0 | 0 | 0 |
| FAM172A | Q8WUF8-2 | 0 | 0 | 0 | 0 | 0 |
| FAM177A1 | Q8N128-2 | 0 | 0 | 0 | 0 | 0 |
| FAM180B | Q6P0A1 | 0 | 0 | 0 | 0 | 0 |
| FAM186B | Q8IYM0-2 | 0 | 0 | 0 | 0 | 0 |
| FAM20B | O75063 | 0 | 0 | 0 | 0 | 0 |
| FAM210A | Q96ND0 | 0 | 0 | 0 | 0 | 0 |
| FAM234A | Q9H0X4-2 | 0 | 0 | 0 | 0 | 0 |
| FAM3C | Q92520 | 0 | 183165.66 | 526027.26 | 295445.22 | 0 |
| FAM50A | Q14320 | 0 | 0 | 0 | 0 | 0 |
| FAM8A1 | Q9UBU6 | 0 | 0 | 0 | 0 | 0 |
| FAM91A1 | Q658Y4 | 0 | 0 | 0 | 0 | 0 |
| FAM98A | Q8NCA5 | 115132.375 | 27494.83 | 16821.693 | 0 | 0 |
| FAM98B | Q52LJ0-1 | 0 | 254843.88 | 0 | 225601.89 | 0 |
| FAM98B | Q52LJ0 | 156118.64 | 33636.574 | 0 | 0 | 0 |
| FAP | Q12884 | 0 | 0 | 0 | 0 | 0 |
| FAP | Q12884-2 | 0 | 0 | 0 | 0 | 0 |
| FARP1 | Q9Y4F1 | 0 | 220347.026 | 246371.28 | 199120.903 | 0 |
| FARP1 | Q9Y4F1-2 | 0 | 0 | 0 | 0 | 0 |
| FARSA | Q9Y285 | 338953.97 | 149889.34 | 628934.9 | 168229.28 | 0 |
| FARSA | Q9Y285-2 | 0 | 37762.617 | 78390.336 | 27072.486 | 0 |
| FARSB | Q9NSD9 | 283503.12 | 204342.097 | 320140.984 | 172097.814 | 0 |
| FASN | P49327 | 513331.4 | 389710.065 | 606401.094 | 356283.995 | 0 |
| FAT3 | Q8TDW7-1 | 0 | 0 | 0 | 0 | 0 |
| FAT4 | Q6V0I7 | 0 | 85090.98 | 0 | 86142.086 | 0 |
| FAT4 | Q6V0I7-3 | 0 | 30523.762 | 33408.13 | 0 | 0 |
| FAU | P62861 | 0 | 0 | 0 | 0 | 0 |
| FBF1 | Q8TES7-2 | 0 | 0 | 0 | 0 | 0 |
| FBL | P22087 | 277642.34 | 410119.78 | 532043.99 | 418611.753 | 0 |
| FBLIM1 | Q8WUP2-3 | 0 | 0 | 0 | 0 | 0 |
| FBLN1 | P23142 | 533741.51 | 495913.69 | 757905.4 | 669519.21 | 0 |
| FBLN1 | P23142-4 | 912025.67 | 648350.3 | 922228.084 | 715048.65 | 0 |
| FBLN2 | P98095-2 | 0 | 101715.07 | 661977.666 | 536051.66 | 0 |
| FBLN5 | Q9UBX5 | 0 | 0 | 154521.488 | 0 | 0 |
| FBLN7 | Q53RD9-2 | 0 | 0 | 0 | 0 | 0 |

| Gene | ID | s1_11 | s1_12 | s1_13 | s1_14 | s1_15 |
|---|---|---|---|---|---|---|
| FBLN7 | Q53RD9-3 | 0 | 0 | 0 | 0 | 0 |
| FBN1 | P35555 | 79301.98 | 42719.916 | 190888.86 | 106375.147 | 0 |
| FBN2 | P35556 | 0 | 198555.625 | 1529116.95 | 614748.49 | 0 |
| FBN3 | Q75N90 | 0 | 25062.316 | 276016.722 | 83939.07 | 0 |
| FBP1 | P09467 | 0 | 0 | 0 | 0 | 0 |
| FBP2 | O00757 | 0 | 0 | 0 | 0 | 0 |
| FBXL12 | Q9NXK8-2 | 0 | 0 | 0 | 0 | 0 |
| FBXL18 | Q96ME1-4 | 0 | 0 | 0 | 0 | 0 |
| FBXO22 | Q8NEZ5 | 0 | 81547.914 | 0 | 90864.555 | 0 |
| FBXO22 | Q8NEZ5-2 | 0 | 0 | 0 | 0 | 0 |
| FBXW12 | Q6X9E4-2 | 0 | 0 | 0 | 0 | 0 |
| FBXW8 | Q8N3Y1-2 | 0 | 0 | 0 | 0 | 0 |
| FCGBP | Q9Y6R7 | 0 | 0 | 0 | 0 | 0 |
| FCGRT | P55899 | 0 | 52561.1 | 0 | 0 | 0 |
| FCHSD1 | Q86WN1-3 | 0 | 0 | 0 | 0 | 0 |
| FCN1 | O00602 | 0 | 0 | 0 | 0 | 0 |
| FDFT1 | P37268-5 | 0 | 0 | 0 | 0 | 0 |
| FDPS | P14324-2 | 0 | 0 | 230810.06 | 0 | 0 |
| FDX1 | P10109 | 0 | 0 | 0 | 0 | 0 |
| FDX2 | Q6P4F2 | 0 | 0 | 0 | 0 | 0 |
| FECH | P22830-2 | 0 | 0 | 0 | 0 | 0 |
| FEN1 | P39748 | 516192.6 | 329980.068 | 175038.797 | 224753.53 | 0 |
| FER | P16591-2 | 0 | 0 | 0 | 0 | 0 |
| FERMT2 | Q96AC1-3 | 0 | 180682.84 | 268508.278 | 170744.22 | 0 |
| FERMT2 | Q96AC1-2 | 0 | 0 | 0 | 0 | 0 |
| FERMT3 | Q86UX7-2 | 0 | 0 | 0 | 0 | 0 |
| FGA | P02671-2 | 67536.195 | 62096.78 | 536270.284 | 222618.08 | 72451.61 |
| FGA | P02671 | 0 | 89230.766 | 88841.4 | 45774.35 | 0 |
| FGB | P02675 | 136602.92 | 301700.966 | 790568.164 | 319348.843 | 209362.72 |
| FGF2 | P09038-1 | 0 | 0 | 0 | 0 | 0 |
| FGG | P02679-2 | 81231.984 | 166581.515 | 838063.676 | 214949.046 | 113156.55 |
| FGGY | Q96C11-3 | 0 | 0 | 0 | 0 | 0 |
| FGL2 | Q14314 | 0 | 0 | 0 | 0 | 0 |
| FH | P07954-2 | 1001575.75 | 366016.107 | 898711.39 | 435075.979 | 0 |
| FHL1 | Q13642-1 | 254752.49 | 169951.53 | 123380.824 | 183086.495 | 156687.34 |
| FHL2 | Q14192 | 0 | 0 | 0 | 0 | 0 |
| FHL3 | Q13643 | 41462.316 | 38775.953 | 50819.258 | 0 | 0 |
| FHOD1 | Q9Y613 | 0 | 0 | 0 | 0 | 0 |
| FIBIN | Q8TAL6 | 0 | 0 | 0 | 0 | 0 |
| FIBP | O43427-2 | 0 | 0 | 0 | 67522.414 | 0 |
| FILIP1 | Q7Z7B0-2 | 0 | 0 | 0 | 0 | 0 |
| FIP1L1 | Q6UN15-3 | 301894.75 | 228190.75 | 331675.4 | 219245.66 | 0 |
| FIP1L1 | Q6UN15-5 | 230448.12 | 138397.75 | 95466.67 | 127759.04 | 0 |

| Gene | ID | s1_11 | s1_12 | s1_13 | s1_14 | s1_15 |
|---|---|---|---|---|---|---|
| FIS1 | Q9Y3D6 | 0 | 0 | 0 | 0 | 0 |
| FITM1 | A5D6W6 | 0 | 0 | 0 | 0 | 0 |
| FITM2 | Q8N6M3 | 0 | 0 | 0 | 0 | 0 |
| FKBP10 | Q96AY3 | 1083361.34 | 336412.36 | 1608016.86 | 823219.295 | 0 |
| FKBP11 | Q9NYL4-2 | 0 | 0 | 0 | 0 | 0 |
| FKBP14 | Q9NWM8 | 0 | 0 | 0 | 0 | 0 |
| FKBP15 | Q5T1M5-2 | 0 | 0 | 0 | 0 | 0 |
| FKBP15 | Q5T1M5 | 0 | 0 | 0 | 0 | 0 |
| FKBP1A | P62942 | 0 | 280162.53 | 0 | 0 | 0 |
| FKBP2 | P26885 | 0 | 387097.78 | 392908.75 | 350334.7 | 0 |
| FKBP3 | Q00688 | 0 | 0 | 322210.9 | 0 | 0 |
| FKBP4 | Q02790 | 1221730.8 | 532124.44 | 516128.2 | 613241.3 | 0 |
| FKBP5 | Q13451 | 0 | 450016.635 | 49187.582 | 375823.78 | 0 |
| FKBP7 | Q9Y680-3 | 327863.94 | 93588.43 | 346979.28 | 106157.42 | 0 |
| FKBP8 | Q14318-2 | 0 | 206466.665 | 101777.751 | 203517.7 | 0 |
| FKBP9 | O95302 | 0 | 425553.216 | 1098974.695 | 631033.62 | 0 |
| FKBP9 | O95302-3 | 0 | 0 | 0 | 0 | 0 |
| FLAD1 | Q8NFF5-2 | 0 | 0 | 0 | 0 | 0 |
| FLCN | Q8NFG4 | 0 | 0 | 0 | 0 | 0 |
| FLG | P20930 | 0 | 0 | 0 | 0 | 0 |
| FLG2 | Q5D862 | 644902.94 | 0 | 0 | 0 | 0 |
| FLI1 | Q01543-2 | 0 | 0 | 0 | 0 | 0 |
| FLII | Q13045-2 | 0 | 113840.46 | 0 | 118291.25 | 0 |
| FLII | Q13045-3 | 0 | 31370.908 | 0 | 0 | 0 |
| FLNA | P21333-2 | 1343854.246 | 1290338.55 | 2091093.75 | 1671836.58 | 156690.22 |
| FLNB | O75369-2 | 583927.34 | 652201.758 | 1661519.18 | 1118063.14 | 95567.984 |
| FLNB | O75369-8 | 78615.2 | 140303.6 | 125319.98 | 181582.8 | 95567.984 |
| FLNC | Q14315 | 1179228.94 | 819923.41 | 1720145.04 | 1112771.97 | 572204.19 |
| FLNC | Q14315-2 | 639377.88 | 571973.03 | 659132.92 | 613602.37 | 572204.19 |
| FLOT1 | O75955 | 0 | 118130.59 | 47899.948 | 117567.02 | 0 |
| FLOT2 | Q14254 | 0 | 0 | 54726.69 | 0 | 0 |
| FLRT2 | O43155 | 0 | 74879.766 | 0 | 105909.06 | 0 |
| FLVCR1 | Q9Y5Y0-2 | 0 | 0 | 0 | 0 | 0 |
| FLVCR2 | Q9UPI3 | 0 | 0 | 0 | 0 | 0 |
| FMNL2 | Q96PY5-3 | 0 | 0 | 0 | 0 | 0 |
| FMNL3 | Q8IVF7-2 | 0 | 0 | 0 | 88436.58 | 0 |
| FMOD | Q06828 | 0 | 0 | 430786.993 | 279057.12 | 0 |
| FMR1 | Q06787-3 | 0 | 148618.69 | 219266.5 | 144999.5 | 0 |
| FMR1 | Q06787-2 | 56643.67 | 42323.438 | 61262.836 | 32460.727 | 0 |
| FN1 | P02751-1 | 635021.64 | 617654.6 | 1372790.66 | 1553730.05 | 74718.734 |
| FN1 | P02751 | 254203.39 | 241165.81 | 332616.9 | 402673.94 | 74718.734 |
| FN1 | P02751-10 | 254795.16 | 240057.66 | 334136.84 | 399394.8 | 74718.734 |
| FN3K | Q9H479 | 0 | 0 | 0 | 0 | 0 |

| Gene | ID | s1_11 | s1_12 | s1_13 | s1_14 | s1_15 |
|---|---|---|---|---|---|---|
| FN3KRP | Q9HA64 | 0 | 97824.016 | 0 | 109157.13 | 0 |
| FNBP1 | Q96RU3-2 | 0 | 119032.516 | 41063.418 | 94645.77 | 0 |
| FNBP1L | Q5T0N5-2 | 0 | 81784.67 | 0 | 0 | 0 |
| FNBP4 | Q8N3X1-2 | 0 | 0 | 0 | 0 | 0 |
| FNDC1 | Q4ZHG4 | 474694.8 | 0 | 0 | 0 | 0 |
| FNDC1 | Q4ZHG4-2 | 0 | 0 | 0 | 0 | 0 |
| FNDC3A | Q9Y2H6-2 | 0 | 0 | 50196.742 | 25509.248 | 0 |
| FNDC3B | Q53EP0 | 0 | 0 | 23161.625 | 0 | 0 |
| FNTA | P49354 | 0 | 85171.336 | 0 | 86128.47 | 0 |
| FNTB | P49356 | 0 | 194989.77 | 0 | 0 | 0 |
| FNTB | P49356-2 | 0 | 0 | 0 | 0 | 0 |
| FOCAD | Q5VW36 | 0 | 0 | 0 | 0 | 0 |
| FOXC1 | Q12948 | 0 | 68038.42 | 0 | 0 | 0 |
| FOXK1 | P85037 | 0 | 305377.97 | 0 | 160036.19 | 0 |
| FOXK1 | P85037-2 | 0 | 0 | 0 | 0 | 0 |
| FOXM1 | Q08050-2 | 0 | 0 | 0 | 0 | 0 |
| FOXO3 | O43524-2 | 0 | 0 | 0 | 0 | 0 |
| FOXP1 | Q9H334-4 | 0 | 38646.105 | 40506.402 | 0 | 0 |
| FOXP2 | O15409-4 | 0 | 0 | 0 | 0 | 0 |
| FOXP4 | Q8IVH2-2 | 0 | 38646.105 | 40506.402 | 0 | 0 |
| FRAS1 | Q86XX4-2 | 0 | 0 | 24272.129 | 0 | 0 |
| FREM1 | Q5H8C1 | 0 | 0 | 0 | 0 | 0 |
| FREM2 | Q5SZK8-2 | 0 | 0 | 0 | 0 | 0 |
| FREM2 | Q5SZK8 | 0 | 0 | 33568.887 | 37413.38 | 0 |
| FRG1 | Q14331 | 0 | 0 | 0 | 0 | 0 |
| FRMD3 | A2A2Y4-2 | 0 | 0 | 0 | 0 | 0 |
| FRMD4A | Q9P2Q2 | 0 | 0 | 0 | 0 | 0 |
| FRY | Q5TBA9 | 0 | 0 | 0 | 0 | 0 |
| FRYL | O94915 | 0 | 0 | 0 | 0 | 0 |
| FRZB | Q92765 | 0 | 0 | 0 | 0 | 0 |
| FSCN1 | Q16658 | 2307792.2 | 4472096.47 | 2768800.525 | 4457599.38 | 0 |
| FSCN2 | O14926-2 | 0 | 0 | 0 | 0 | 0 |
| FSD1 | Q9BTV5 | 0 | 0 | 0 | 0 | 0 |
| FSD1L | Q9BXM9-2 | 0 | 0 | 0 | 0 | 0 |
| FSD2 | A1L4K1-2 | 0 | 0 | 0 | 0 | 0 |
| FSTL1 | Q12841-2 | 0 | 0 | 0 | 0 | 0 |
| FTH1 | P02794 | 652575 | 0 | 1094867 | 131662.88 | 0 |
| FTL | P02792 | 892985.2 | 182331.73 | 1582073.6 | 355615.194 | 0 |
| FTO | Q9C0B1 | 0 | 231675.103 | 210825.083 | 183608.33 | 0 |
| FTSJ3 | Q8IY81 | 74677.66 | 119979.154 | 0 | 54356.74 | 0 |
| FUBP1 | Q96AE4 | 1721134 | 803213.4 | 1280454.42 | 822871 | 0 |
| FUBP1 | Q96AE4-2 | 1763044.5 | 1024803.68 | 1354267.467 | 825638.56 | 0 |
| FUBP3 | Q96I24 | 246767.86 | 296493.08 | 1146003.12 | 978233.667 | 0 |

| Gene | ID | s1_11 | s1_12 | s1_13 | s1_14 | s1_15 |
|---|---|---|---|---|---|---|
| FUCA1 | P04066 | 0 | 0 | 0 | 0 | 0 |
| FUCA2 | Q9BTY2-2 | 0 | 0 | 0 | 0 | 0 |
| FUNDC2 | Q9BWH2 | 0 | 0 | 0 | 0 | 0 |
| FUS | P35637-2 | 1265193.04 | 721342.15 | 1296888.29 | 761576.282 | 0 |
| FUT11 | Q495W5-2 | 0 | 101280.664 | 0 | 104823.81 | 0 |
| FXN | Q16595 | 0 | 0 | 0 | 0 | 0 |
| FXR1 | P51114 | 257087.235 | 142107.219 | 277987.165 | 165390.89 | 0 |
| FXR1 | P51114-2 | 0 | 0 | 0 | 0 | 0 |
| FXR2 | P51116 | 54549.543 | 127618.67 | 0 | 82227.93 | 0 |
| FYCO1 | Q9BQS8-4 | 0 | 0 | 0 | 0 | 0 |
| FYN | P06241 | 0 | 0 | 0 | 0 | 0 |
| FYTTD1 | Q96QD9-2 | 0 | 0 | 0 | 0 | 0 |
| FYTTD1 | Q96QD9 | 121609.836 | 68352.12 | 0 | 65484.312 | 0 |
| FZD2 | Q14332 | 0 | 0 | 0 | 0 | 0 |
| G3BP1 | Q13283 | 934382.88 | 551406.737 | 950381.067 | 607338.437 | 0 |
| G3BP2 | Q9UN86 | 0 | 230875.6 | 0 | 294598 | 0 |
| G3BP2 | Q9UN86-2 | 99006.18 | 0 | 0 | 0 | 0 |
| G6PC3 | Q9BUM1 | 0 | 0 | 51111.49 | 0 | 0 |
| G6PD | P11413-2 | 414086.75 | 373229.48 | 656746.434 | 368597.146 | 0 |
| GAA | P10253 | 0 | 0 | 0 | 143984.19 | 0 |
| GAB1 | Q13480-2 | 0 | 129210.77 | 0 | 0 | 0 |
| GABARAPL2 | P60520 | 0 | 0 | 0 | 0 | 0 |
| GABPA | Q06546 | 0 | 175427.87 | 38975.79 | 144313.58 | 0 |
| GABPB1 | Q06547-2 | 0 | 0 | 0 | 0 | 0 |
| GADD45GIP1 | Q8TAE8 | 0 | 0 | 0 | 0 | 0 |
| GAK | O14976-2 | 0 | 20264.562 | 0 | 0 | 0 |
| GALC | P54803 | 0 | 0 | 0 | 104353.59 | 0 |
| GALC | P54803-4 | 0 | 0 | 0 | 0 | 0 |
| GALE | Q14376 | 0 | 187744.7 | 0 | 160085.03 | 0 |
| GALK1 | P51570-2 | 0 | 28414.254 | 432396.22 | 142105.72 | 0 |
| GALM | Q96C23 | 0 | 241529.5 | 0 | 177693.38 | 0 |
| GALNS | P34059 | 0 | 0 | 0 | 0 | 0 |
| GALNT1 | Q10472 | 0 | 0 | 0 | 0 | 0 |
| GALNT2 | Q10471-2 | 0 | 110560.4 | 0 | 115194.93 | 0 |
| GALNT2 | Q10471 | 0 | 0 | 87580.375 | 0 | 0 |
| GALT | P07902 | 0 | 0 | 0 | 0 | 0 |
| GAMT | Q14353 | 346380.6 | 105041.49 | 0 | 210713.62 | 0 |
| GANAB | Q14697 | 695276.76 | 905005.825 | 1099977.115 | 1044833.38 | 0 |
| GANAB | Q14697-2 | 617684.1 | 811235.25 | 1054974.038 | 974635.6 | 0 |
| GAP43 | P17677-2 | 0 | 0 | 280079.22 | 0 | 0 |
| GAPDH | P04406 | 15163607.63 | 8524051.965 | 24451012.51 | 9700577.5 | 1548856.57 |
| GAPDHS | O14556 | 0 | 0 | 0 | 0 | 0 |
| GAPVD1 | Q14C86-2 | 0 | 0 | 0 | 57703.523 | 0 |

| Gene | ID | s1_11 | s1_12 | s1_13 | s1_14 | s1_15 |
|---|---|---|---|---|---|---|
| GAR1 | Q9NY12-2 | 89161.85 | 67641.773 | 45769.145 | 127797.303 | 0 |
| GARS1 | P41250 | 196627.5 | 703510.494 | 368799.88 | 487219.97 | 0 |
| GART | P22102 | 295220.72 | 533458.914 | 367651.554 | 510141.232 | 0 |
| GAS1 | P54826 | 0 | 0 | 0 | 0 | 0 |
| GAS2 | O43903 | 0 | 659926.925 | 1096233.293 | 950189.67 | 0 |
| GAS2L3 | Q86XJ1 | 0 | 0 | 0 | 0 | 0 |
| GATAD1 | Q8WUU5 | 0 | 0 | 0 | 0 | 0 |
| GATAD2A | Q86YP4-2 | 278184.99 | 41423.25 | 0 | 0 | 0 |
| GATAD2B | Q8WXI9 | 57404.656 | 0 | 0 | 0 | 0 |
| GATD1 | Q8NB37 | 0 | 0 | 0 | 0 | 0 |
| GATD1 | Q8NB37-2 | 0 | 0 | 0 | 0 | 0 |
| GATD3B | A0A0B4J2D5 | 398447.03 | 165123.62 | 472923.7 | 240527.66 | 0 |
| GATD3B | A0A0B4J2D5-2 | 0 | 0 | 0 | 0 | 0 |
| GATM | P50440-2 | 0 | 0 | 0 | 0 | 0 |
| GBA | P04062-2 | 0 | 0 | 0 | 0 | 0 |
| GBE1 | Q04446 | 0 | 96400.41 | 0 | 112108.12 | 0 |
| GBF1 | Q92538-2 | 0 | 97893.03 | 14938.251 | 0 | 0 |
| GBP1 | P32455 | 0 | 0 | 0 | 0 | 0 |
| GBP3 | Q9H0R5-4 | 0 | 0 | 0 | 0 | 0 |
| GC | P02774-3 | 0 | 0 | 0 | 0 | 0 |
| GCA | P28676 | 0 | 0 | 0 | 0 | 0 |
| GCDH | Q92947 | 0 | 241134.184 | 43521.105 | 178012.8 | 0 |
| GCHFR | P30047-2 | 0 | 0 | 0 | 0 | 0 |
| GCLC | P48506 | 0 | 0 | 0 | 0 | 0 |
| GCLM | P48507-2 | 0 | 0 | 0 | 0 | 0 |
| GCN1 | Q92616 | 0 | 136928.84 | 234516.067 | 119996.45 | 0 |
| GCSH | P23434 | 818953.7 | 0 | 0 | 0 | 0 |
| GDF5 | P43026 | 0 | 0 | 0 | 0 | 0 |
| GDI1 | P31150 | 1465423.21 | 1441800.55 | 1689865.293 | 1651016.81 | 0 |
| GDI2 | P50395 | 1657612.26 | 1101551.533 | 2253817.465 | 1487546.91 | 0 |
| GDPD1 | Q8N9F7-2 | 0 | 0 | 0 | 0 | 0 |
| GEMIN4 | P57678 | 0 | 0 | 0 | 0 | 0 |
| GEMIN5 | Q8TEQ6 | 0 | 0 | 0 | 0 | 0 |
| GET3 | O43681 | 642860.9 | 318932.2 | 574422 | 558328.2 | 0 |
| GET4 | Q7L5D6 | 0 | 125418.39 | 0 | 134445.83 | 0 |
| GET4 | Q7L5D6-2 | 0 | 0 | 0 | 0 | 0 |
| GFM1 | Q96RP9-2 | 0 | 96135.73 | 0 | 0 | 0 |
| GFM2 | Q969S9-2 | 0 | 0 | 0 | 0 | 0 |
| GFPT1 | Q06210-2 | 322857.72 | 345180.93 | 707228.265 | 408538.103 | 0 |
| GFPT2 | O94808 | 0 | 118830.4 | 0 | 106658.13 | 0 |
| GFRA1 | P56159-2 | 0 | 0 | 0 | 0 | 0 |
| GGA1 | Q9UJY5-3 | 0 | 55152.797 | 0 | 0 | 0 |
| GGA1 | Q9UJY5-2 | 0 | 0 | 0 | 0 | 0 |

| Gene | ID | s1_11 | s1_12 | s1_13 | s1_14 | s1_15 |
|---|---|---|---|---|---|---|
| GGA2 | Q9UJY4 | 0 | 0 | 0 | 0 | 0 |
| GGACT | Q9BVM4 | 0 | 0 | 0 | 0 | 0 |
| GGCT | O75223 | 0 | 0 | 0 | 0 | 0 |
| GGCX | P38435-2 | 0 | 0 | 0 | 0 | 0 |
| GGH | Q92820 | 410679.56 | 182798.51 | 519728.546 | 253760.563 | 0 |
| GGT5 | P36269-2 | 0 | 0 | 0 | 0 | 0 |
| GHITM | Q9H3K2 | 0 | 0 | 0 | 0 | 0 |
| GID8 | Q9NWU2 | 0 | 137534.11 | 0 | 111922.93 | 0 |
| GIGYF2 | Q6Y7W6-3 | 0 | 0 | 0 | 0 | 0 |
| GIGYF2 | Q6Y7W6-4 | 0 | 0 | 0 | 0 | 0 |
| GIMAP4 | Q9NUV9 | 0 | 31868.43 | 0 | 46740.02 | 0 |
| GINS1 | Q14691 | 0 | 0 | 0 | 0 | 0 |
| GINS2 | Q9Y248 | 0 | 0 | 0 | 0 | 0 |
| GINS3 | Q9BRX5-3 | 0 | 0 | 0 | 0 | 0 |
| GINS4 | Q9BRT9 | 0 | 0 | 0 | 0 | 0 |
| GIPC1 | O14908-2 | 0 | 0 | 0 | 0 | 0 |
| GIT1 | Q9Y2X7-3 | 0 | 104172.937 | 38192.895 | 0 | 0 |
| GIT2 | Q14161-5 | 0 | 97178.125 | 195970.31 | 149978.81 | 0 |
| GIT2 | Q14161-3 | 0 | 44569.94 | 51350.46 | 47127.97 | 0 |
| GLA | P06280 | 0 | 0 | 0 | 0 | 0 |
| GLB1 | P16278-3 | 0 | 0 | 234288.56 | 125204.48 | 0 |
| GLB1 | P16278-2 | 0 | 0 | 0 | 0 | 0 |
| GLCE | O94923 | 0 | 0 | 0 | 0 | 0 |
| GLE1 | Q53GS7-2 | 0 | 0 | 0 | 0 | 0 |
| GLG1 | Q92896-2 | 271793.1 | 539126.422 | 617395.516 | 560747.824 | 0 |
| GLI3 | P10071 | 0 | 0 | 0 | 0 | 0 |
| GLIPR2 | Q9H4G4 | 0 | 0 | 0 | 0 | 0 |
| GLMN | Q92990 | 0 | 0 | 0 | 0 | 0 |
| GLO1 | Q04760 | 649995.75 | 450546.22 | 501805.7 | 535205.56 | 0 |
| GLO1 | Q04760-2 | 0 | 37185.7 | 53820.94 | 93272.6 | 0 |
| GLOD4 | Q9HC38-2 | 661170.116 | 373326.913 | 361701.1 | 307102.84 | 0 |
| GLRB | P48167-2 | 0 | 0 | 0 | 0 | 0 |
| GLRX | P35754 | 0 | 41332.293 | 43600.277 | 0 | 0 |
| GLRX3 | O76003 | 413309.97 | 199059.6 | 198065.34 | 230313.92 | 0 |
| GLRX5 | Q86SX6 | 0 | 0 | 0 | 0 | 0 |
| GLS | O94925-3 | 0 | 85636.55 | 143051.64 | 97372.52 | 0 |
| GLT8D1 | Q68CQ7-2 | 0 | 0 | 0 | 0 | 0 |
| GLT8D2 | Q9H1C3 | 0 | 0 | 46113.348 | 81337.85 | 0 |
| GLTP | Q9NZD2 | 0 | 0 | 0 | 0 | 0 |
| GLUD1 | P00367 | 229415.27 | 143591.78 | 412060.22 | 154802.86 | 0 |
| GLUD1 | P00367-3 | 0 | 23385.088 | 35195.29 | 42015.793 | 0 |
| GLUL | P15104 | 111410.99 | 0 | 0 | 0 | 0 |
| GLYR1 | Q49A26-2 | 41897.535 | 158471.489 | 187547.56 | 151269.617 | 0 |

| Gene | ID | s1_11 | s1_12 | s1_13 | s1_14 | s1_15 |
|---|---|---|---|---|---|---|
| GM2A | P17900 | 0 | 0 | 0 | 0 | 0 |
| GMDS | O60547-2 | 171927.38 | 520256.2 | 214230.95 | 463930.62 | 0 |
| GMEB1 | Q9Y692-2 | 0 | 0 | 0 | 0 | 0 |
| GMEB2 | Q9UKD1 | 0 | 0 | 0 | 0 | 0 |
| GMFB | P60983 | 457393.3 | 774038.7 | 515870.6 | 713654.75 | 0 |
| GMFG | O60234 | 0 | 0 | 0 | 0 | 0 |
| GMPPA | Q96IJ6-2 | 0 | 0 | 0 | 0 | 0 |
| GMPPB | Q9Y5P6-2 | 0 | 120850.016 | 0 | 0 | 0 |
| GMPR | P36959 | 0 | 0 | 0 | 0 | 0 |
| GMPR2 | Q9P2T1-2 | 0 | 86697.06 | 0 | 0 | 0 |
| GMPS | P49915 | 753136.94 | 612549.56 | 445604.78 | 522778 | 0 |
| GMPS | P49915-2 | 0 | 46331.71 | 67691.11 | 26469.555 | 0 |
| GNA11 | P29992 | 0 | 112646.79 | 0 | 113669.78 | 0 |
| GNA13 | Q14344 | 0 | 276538.62 | 0 | 283789.34 | 0 |
| GNA14 | O95837 | 0 | 0 | 0 | 0 | 0 |
| GNAI1 | P63096 | 0 | 275844.47 | 447137.03 | 291380.7 | 0 |
| GNAI2 | P04899 | 514135.38 | 734125.765 | 888784.407 | 697653.5 | 0 |
| GNAI2 | P04899-4 | 521684 | 765384 | 844010.8 | 689764.94 | 0 |
| GNAI3 | P08754 | 558185.1 | 502969.78 | 767131.33 | 548631.744 | 0 |
| GNAO1 | P09471-2 | 0 | 119434.65 | 335638.16 | 227945.78 | 0 |
| GNAQ | P50148 | 0 | 126714.33 | 0 | 0 | 0 |
| GNAS | Q5JWF2 | 0 | 171551.9 | 0 | 183342.73 | 0 |
| GNAS | Q5JWF2-2 | 0 | 0 | 0 | 0 | 0 |
| GNAS | P63092-2 | 0 | 0 | 0 | 0 | 0 |
| GNB1 | P62873 | 710473.536 | 463586.46 | 1101606.227 | 726200.56 | 0 |
| GNB2 | P62879 | 437872.814 | 856785.44 | 519073.745 | 1269022.78 | 0 |
| GNB4 | Q9HAV0 | 0 | 639227.3 | 119512.52 | 442271.84 | 0 |
| GNE | Q9Y223-2 | 0 | 0 | 0 | 0 | 0 |
| GNG12 | Q9UBI6 | 0 | 0 | 0 | 0 | 0 |
| GNG2 | P59768 | 0 | 0 | 0 | 0 | 0 |
| GNL1 | P36915 | 0 | 71190.49 | 0 | 61791.555 | 0 |
| GNL1 | P36915-2 | 0 | 0 | 0 | 0 | 0 |
| GNL2 | Q13823 | 0 | 24633.68 | 0 | 0 | 0 |
| GNL3 | Q9BVP2-2 | 0 | 164492.47 | 0 | 135900.56 | 0 |
| GNPAT | O15228-2 | 0 | 0 | 0 | 0 | 0 |
| GNPDA1 | P46926 | 505980.22 | 465677.722 | 418134.312 | 514560.97 | 0 |
| GNPDA1 | P46926-2 | 0 | 0 | 0 | 0 | 0 |
| GNPDA2 | Q8TDQ7-3 | 314170.22 | 112040.1 | 249112.34 | 191464.11 | 0 |
| GNPNAT1 | Q96EK6 | 0 | 0 | 107799.58 | 66135.32 | 0 |
| GNS | P15586 | 0 | 0 | 0 | 0 | 0 |
| GOLGA2 | Q08379-2 | 0 | 0 | 0 | 0 | 0 |
| GOLGA2 | Q08379 | 0 | 58711.42 | 61779.367 | 72408.808 | 0 |
| GOLGA3 | Q08378-2 | 0 | 0 | 40087.62 | 0 | 0 |

| Gene | ID | s1_11 | s1_12 | s1_13 | s1_14 | s1_15 |
|---|---|---|---|---|---|---|
| GOLGA4 | Q13439-3 | 0 | 0 | 0 | 0 | 0 |
| GOLGA5 | Q8TBA6-2 | 0 | 0 | 0 | 0 | 0 |
| GOLGA7 | Q7Z5G4 | 0 | 0 | 0 | 0 | 0 |
| GOLGB1 | Q14789-2 | 0 | 0 | 19669.244 | 0 | 0 |
| GOLIM4 | O00461 | 0 | 0 | 43706.996 | 34224.297 | 0 |
| GOLM1 | Q8NBJ4-2 | 0 | 0 | 0 | 0 | 0 |
| GOLM2 | Q6P4E1-2 | 0 | 0 | 0 | 0 | 0 |
| GOLPH3 | Q9H4A6 | 0 | 0 | 0 | 0 | 0 |
| GOLT1B | Q9Y3E0 | 0 | 228752.72 | 47861.926 | 396334.06 | 0 |
| GOPC | Q9HD26-2 | 0 | 0 | 0 | 0 | 0 |
| GORAB | Q5T7V8-2 | 0 | 0 | 0 | 0 | 0 |
| GORASP1 | Q9BQQ3-3 | 0 | 0 | 0 | 0 | 0 |
| GORASP2 | Q9H8Y8-3 | 0 | 124010.624 | 244397.27 | 191433.494 | 0 |
| GORASP2 | Q9H8Y8-2 | 0 | 0 | 33478.383 | 31195.717 | 0 |
| GOSR1 | O95249-2 | 0 | 0 | 0 | 0 | 0 |
| GOSR2 | O14653-2 | 0 | 55775.477 | 0 | 67297.7 | 0 |
| GOT1 | P17174 | 549447.7 | 437242.17 | 776964.05 | 633239.037 | 0 |
| GOT2 | P00505 | 0 | 317087.247 | 965920.695 | 367630.373 | 0 |
| GPAA1 | O43292-2 | 0 | 0 | 0 | 0 | 0 |
| GPAA1 | O43292 | 0 | 0 | 0 | 0 | 0 |
| GPATCH1 | Q9BRR8 | 0 | 0 | 0 | 0 | 0 |
| GPATCH8 | Q9UKJ3-2 | 0 | 42629.3 | 35046.367 | 0 | 0 |
| GPC1 | P35052 | 0 | 54972.95 | 0 | 0 | 0 |
| GPC3 | P51654-2 | 0 | 0 | 0 | 0 | 0 |
| GPC4 | O75487 | 0 | 270980.97 | 702863.44 | 293255.34 | 0 |
| GPC4 | O75487-2 | 0 | 0 | 0 | 0 | 0 |
| GPC6 | Q9Y625 | 211361.5 | 430632.88 | 622589.96 | 656232.08 | 0 |
| GPCPD1 | Q9NPB8 | 0 | 0 | 0 | 0 | 0 |
| GPD1 | P21695 | 0 | 0 | 0 | 0 | 0 |
| GPD1 | P21695-2 | 0 | 0 | 0 | 0 | 0 |
| GPD1L | Q8N335 | 0 | 0 | 0 | 0 | 0 |
| GPD2 | P43304 | 0 | 133757.22 | 209486.38 | 141656.75 | 0 |
| GPD2 | P43304-2 | 0 | 63719.727 | 81369.512 | 113485.402 | 0 |
| GPHN | Q9NQX3-2 | 0 | 127060.73 | 0 | 102487.766 | 0 |
| GPI | P06744 | 581840 | 1129144.02 | 1151280.087 | 969301.2 | 0 |
| GPKOW | Q92917 | 243788.247 | 117285.368 | 34702.426 | 77300.28 | 0 |
| GPM6B | Q13491-2 | 0 | 0 | 0 | 0 | 0 |
| GPN1 | Q9HCN4-5 | 0 | 0 | 0 | 0 | 0 |
| GPNMB | Q14956-2 | 0 | 0 | 0 | 0 | 0 |
| GPR180 | Q86V85 | 0 | 0 | 0 | 0 | 0 |
| GPR89A | B7ZAQ6-2 | 0 | 0 | 0 | 0 | 0 |
| GPS1 | Q13098-5 | 0 | 0 | 0 | 0 | 0 |
| GPS2 | Q13227-2 | 0 | 0 | 0 | 0 | 0 |

| Gene | ID | s1_11 | s1_12 | s1_13 | s1_14 | s1_15 |
|---|---|---|---|---|---|---|
| GPSM1 | Q86YR5-4 | 0 | 130494.65 | 0 | 93391.75 | 0 |
| GPSM1 | Q86YR5 | 0 | 35768.742 | 63531.277 | 0 | 0 |
| GPT | P24298 | 0 | 0 | 0 | 0 | 0 |
| GPT2 | Q8TD30-2 | 0 | 0 | 0 | 0 | 0 |
| GPX1 | P07203 | 0 | 0 | 0 | 0 | 0 |
| GPX3 | P22352 | 0 | 0 | 0 | 0 | 0 |
| GPX4 | P36969-2 | 0 | 0 | 0 | 52501.375 | 0 |
| GPX7 | Q96SL4 | 0 | 273528.235 | 43898.047 | 0 | 0 |
| GPX8 | Q8TED1 | 0 | 0 | 83906.484 | 52219.85 | 0 |
| GRAMD1A | Q96CP6-2 | 0 | 0 | 0 | 0 | 0 |
| GRB2 | P62993 | 0 | 0 | 0 | 0 | 0 |
| GRHPR | Q9UBQ7 | 513841.22 | 554650.46 | 1030033.17 | 648186.68 | 0 |
| GRID1 | Q9ULK0 | 0 | 0 | 0 | 0 | 0 |
| GRIPAP1 | Q4V328 | 0 | 110132.18 | 0 | 95099.57 | 0 |
| GRK2 | P25098 | 0 | 0 | 0 | 0 | 0 |
| GRN | P28799-2 | 0 | 0 | 0 | 0 | 0 |
| GRPEL1 | Q9HAV7 | 0 | 0 | 0 | 0 | 0 |
| GRSF1 | Q12849 | 0 | 92285.45 | 0 | 89430.125 | 0 |
| GRSF1 | Q12849-5 | 0 | 38328.01 | 29347.41 | 0 | 0 |
| GRWD1 | Q9BQ67 | 299973.56 | 224904.02 | 272543.47 | 268588 | 0 |
| GSDMA | Q96QA5 | 203112.78 | 0 | 0 | 0 | 0 |
| GSDMD | P57764 | 0 | 0 | 0 | 0 | 0 |
| GSDME | O60443 | 0 | 0 | 0 | 0 | 0 |
| GSK3A | P49840 | 0 | 84867.97 | 0 | 294801.12 | 0 |
| GSK3B | P49841-2 | 0 | 0 | 0 | 0 | 0 |
| GSKIP | Q9P0R6 | 0 | 0 | 0 | 0 | 0 |
| GSN | P06396 | 1030776.874 | 728289.995 | 1012870.016 | 1325177.287 | 67260.81 |
| GSPT1 | P15170-3 | 558066.103 | 295348.316 | 38169.46 | 268856.25 | 0 |
| GSPT1 | P15170-2 | 0 | 0 | 0 | 31640.438 | 0 |
| GSPT2 | Q8IYD1 | 0 | 213874.34 | 0 | 162759.17 | 0 |
| GSR | P00390-2 | 502340.75 | 291876.404 | 385783.682 | 265073.697 | 0 |
| GSS | P48637 | 969713.1 | 400436.846 | 615040.47 | 382190.5 | 0 |
| GSS | P48637-2 | 0 | 0 | 0 | 0 | 0 |
| GSTA4 | O15217 | 0 | 0 | 0 | 0 | 0 |
| GSTK1 | Q9Y2Q3-2 | 0 | 0 | 0 | 0 | 0 |
| GSTM1 | P09488 | 0 | 255872.02 | 2594747.8 | 362874.75 | 0 |
| GSTM1 | P09488-2 | 0 | 0 | 64858.49 | 0 | 0 |
| GSTM2 | P28161-2 | 780488.5 | 746645.48 | 2057451.466 | 849074.58 | 0 |
| GSTM3 | P21266 | 457763.53 | 249663.95 | 726721.94 | 366107.12 | 0 |
| GSTM4 | Q03013-2 | 0 | 255872.02 | 2588118 | 362213.22 | 0 |
| GSTM5 | P46439 | 0 | 314730.75 | 3052212.2 | 485862.1 | 0 |
| GSTO1 | P78417 | 0 | 0 | 0 | 0 | 0 |
| GSTO1 | P78417-3 | 0 | 0 | 0 | 0 | 0 |

| Gene | ID | s1_11 | s1_12 | s1_13 | s1_14 | s1_15 |
|---|---|---|---|---|---|---|
| GSTP1 | P09211 | 11427737.94 | 2917789.04 | 9062209.36 | 4386592.29 | 48901.734 |
| GSTT1 | P30711 | 0 | 0 | 0 | 0 | 0 |
| GSTT1 | P30711-2 | 0 | 0 | 0 | 0 | 0 |
| GSTT2 | P0CG29 | 0 | 0 | 0 | 0 | 0 |
| GSTZ1 | O43708-2 | 0 | 159143.3 | 0 | 0 | 0 |
| GTF2A1 | P52655 | 0 | 0 | 0 | 0 | 0 |
| GTF2B | Q00403 | 0 | 288610.97 | 0 | 372037 | 0 |
| GTF2E1 | P29083 | 0 | 126910.95 | 0 | 63357.203 | 0 |
| GTF2E2 | P29084 | 0 | 96888.59 | 0 | 66999.375 | 0 |
| GTF2F1 | P35269 | 0 | 340231.2 | 0 | 326642.84 | 0 |
| GTF2F2 | P13984 | 0 | 129090.59 | 0 | 105849.16 | 0 |
| GTF2I | P78347-2 | 756414.34 | 556088.63 | 975294.44 | 728929.687 | 0 |
| GTF3C1 | Q12789-3 | 0 | 76896.03 | 0 | 69839.36 | 0 |
| GTF3C2 | Q8WUA4 | 0 | 0 | 0 | 0 | 0 |
| GTF3C3 | Q9Y5Q9 | 0 | 0 | 0 | 0 | 0 |
| GTF3C4 | Q9UKN8 | 0 | 118455.89 | 0 | 0 | 0 |
| GTF3C5 | Q9Y5Q8-2 | 0 | 170949.52 | 0 | 157081.81 | 0 |
| GTPBP1 | O00178 | 0 | 208188.25 | 0 | 96769.93 | 0 |
| GTPBP10 | A4D1E9-2 | 0 | 0 | 0 | 0 | 0 |
| GTPBP4 | Q9BZE4 | 42955.156 | 155408.61 | 57903.7 | 75345.17 | 0 |
| GTPBP4 | Q9BZE4-2 | 0 | 0 | 0 | 0 | 0 |
| GTPBP6 | O43824 | 0 | 0 | 0 | 0 | 0 |
| GUF1 | Q8N442 | 0 | 0 | 0 | 0 | 0 |
| GUK1 | Q16774-2 | 0 | 104513.89 | 0 | 104667.82 | 0 |
| GULP1 | Q9UBP9-3 | 0 | 0 | 0 | 0 | 0 |
| GULP1 | Q9UBP9-2 | 0 | 0 | 0 | 0 | 0 |
| GUSB | P08236-2 | 0 | 0 | 0 | 0 | 0 |
| GXYLT1 | Q4G148-2 | 0 | 0 | 0 | 0 | 0 |
| GYG1 | P46976-2 | 0 | 0 | 0 | 0 | 0 |
| GYG2 | O15488-2 | 0 | 79233.29 | 21143.648 | 0 | 0 |
| GYPA | P02724-2 | 0 | 0 | 0 | 0 | 0 |
| GYPC | P04921-2 | 0 | 116309.48 | 0 | 113869.266 | 0 |
| GYS1 | P13807 | 42743.707 | 202345.78 | 15772.86 | 175691.14 | 0 |
| H1-0 | P07305 | 135454.52 | 1427908 | 0 | 0 | 0 |
| H1-0 | P07305-2 | 0 | 0 | 0 | 0 | 0 |
| H1-1 | Q02539 | 4443660.56 | 1230419.05 | 5590703.9 | 585831.67 | 131059.46 |
| H1-10 | Q92522 | 4883125.6 | 1912234.63 | 4225909.99 | 2469983.34 | 0 |
| H1-2 | P16403 | 204325.03 | 997752.95 | 883809.46 | 91863.48 | 0 |
| H1-3 | P16402 | 324115.223 | 1380374.76 | 985131.8 | 272223.78 | 0 |
| H1-4 | P10412 | 209970.9 | 1005251.67 | 841501.654 | 92732.41 | 0 |
| H1-5 | P16401 | 0 | 499325.2 | 825681.78 | 62394.594 | 0 |
| H1-6 | P22492 | 0 | 0 | 0 | 0 | 0 |
| H2AC20 | Q16777 | 145664681 | 115031151.5 | 220811484 | 145494243 | 915579 |

| Gene | ID | s1_11 | s1_12 | s1_13 | s1_14 | s1_15 |
|---|---|---|---|---|---|---|
| H2AC21 | Q8IUE6 | 115369157 | 144667882.5 | 229001130.5 | 171628194 | 915579 |
| H2AC4 | P04908 | 145664681 | 115850079.5 | 220811484 | 146745171 | 915579 |
| H2AX | P16104 | 109021048 | 136848801.7 | 219097091.7 | 167393843 | 1109940.9 |
| H2AZ1 | P0C0S5 | 453643.69 | 5085176.108 | 5286514.69 | 359324.315 | 0 |
| H2BC12 | O60814 | 15125716 | 23017190 | 26272415 | 15922944.5 | 342459.53 |
| H2BC20P | Q6DN03 | 0 | 538270.13 | 279338.36 | 192350.58 | 0 |
| H2BC5 | P58876 | 0 | 2157130.2 | 1990016.4 | 3590057.8 | 0 |
| H3-3A | P84243 | 61916.816 | 4485694.175 | 970249.09 | 191884.75 | 0 |
| H3C1 | P68431 | 112669.84 | 802282.538 | 563978.925 | 1030314.21 | 0 |
| H3C15 | Q71DI3 | 59401.176 | 237328.328 | 224014.167 | 160521.34 | 0 |
| H4C1 | P62805 | 4166063.8 | 15144806.84 | 7636098.86 | 3388515.37 | 102039.62 |
| H6PD | O95479-2 | 0 | 145336.55 | 171678.34 | 112701.21 | 0 |
| HAAO | P46952 | 0 | 88229.805 | 0 | 0 | 0 |
| HACD1 | B0YJ81 | 0 | 0 | 0 | 0 | 0 |
| HACD2 | Q6Y1H2 | 0 | 0 | 0 | 0 | 0 |
| HACD3 | Q9P035 | 644513.56 | 1058061.6 | 597334.84 | 1285046.64 | 0 |
| HADH | Q16836-2 | 1389076.4 | 435681.677 | 992629.027 | 508273.975 | 0 |
| HADHA | P40939 | 990342.204 | 831143.88 | 1396214.204 | 1115441.94 | 421320.06 |
| HADHB | P55084-2 | 407555.72 | 341129.7 | 648585.371 | 512004.62 | 0 |
| HAGH | Q16775-2 | 0 | 94837.836 | 0 | 0 | 0 |
| HAL | P42357-2 | 0 | 0 | 0 | 0 | 0 |
| HAPLN1 | P10915 | 0 | 696299.09 | 2508970.47 | 2014806.72 | 0 |
| HAPLN3 | Q96S86 | 0 | 0 | 83487.586 | 0 | 0 |
| HARS | P12081 | 261475.19 | 571343.03 | 608084.72 | 515304.1 | 0 |
| HARS2 | P49590-2 | 0 | 207513.47 | 0 | 197189.52 | 0 |
| HAT1 | O14929 | 217815.44 | 175528.77 | 0 | 170952.1 | 0 |
| HAT1 | O14929-2 | 0 | 0 | 0 | 0 | 0 |
| HAUS1 | Q96CS2 | 0 | 0 | 0 | 0 | 0 |
| HAUS3 | Q68CZ6 | 0 | 15391.107 | 0 | 0 | 0 |
| HAUS4 | Q9H6D7-2 | 0 | 0 | 0 | 0 | 0 |
| HAUS6 | Q7Z4H7-2 | 0 | 0 | 0 | 0 | 0 |
| HBA1 | P69905 | 7742479.813 | 3311210.04 | 15965431.52 | 5442443.61 | 119747.19 |
| HBB | P68871 | 3780534.895 | 530086.95 | 8276265.48 | 2985449.03 | 552933.852 |
| HBD | P02042 | 1870154 | 75308.34 | 5330619.86 | 1484593.63 | 145783.76 |
| HBE1 | P02100 | 6847070.75 | 7818791.62 | 8742227.4 | 7750411 | 0 |
| HBG1 | P69891 | 17347041.84 | 4787103.02 | 14752058.8 | 9617662.5 | 0 |
| HBG2 | P69892 | 17346992.75 | 4678664.1 | 14665843.5 | 9596045.4 | 0 |
| HBM | Q6B0K9 | 0 | 0 | 0 | 0 | 0 |
| HBQ1 | P09105 | 0 | 0 | 0 | 0 | 0 |
| HBS1L | Q9Y450-4 | 0 | 77273.914 | 0 | 65659.28 | 0 |
| HBZ | P02008 | 1072004.484 | 527669.853 | 2974987.96 | 736885.24 | 0 |
| HCCS | P53701 | 0 | 0 | 0 | 0 | 0 |
| HCFC1 | P51610 | 518694.505 | 290427.86 | 881969.455 | 353305.32 | 0 |

| Gene | ID | s1_11 | s1_12 | s1_13 | s1_14 | s1_15 |
|---|---|---|---|---|---|---|
| HCFC1 | P51610-2 | 0 | 0 | 0 | 0 | 0 |
| HCFC2 | Q9Y5Z7 | 0 | 0 | 0 | 0 | 0 |
| HCLS1 | P14317 | 0 | 0 | 0 | 0 | 0 |
| HDAC1 | Q13547 | 0 | 181570.93 | 422788.747 | 199015.786 | 0 |
| HDAC2 | Q92769 | 679911.455 | 283097.415 | 673051.948 | 317512.935 | 0 |
| HDAC2 | Q92769-3 | 0 | 39781.23 | 55351.434 | 42590.664 | 0 |
| HDAC4 | P56524 | 0 | 0 | 0 | 0 | 0 |
| HDAC6 | Q9UBN7 | 0 | 124449.53 | 0 | 119373.58 | 0 |
| HDAC6 | Q9UBN7-2 | 0 | 0 | 0 | 0 | 0 |
| HDAC8 | Q9BY41 | 0 | 0 | 0 | 0 | 0 |
| HDDC2 | Q7Z4H3-2 | 0 | 0 | 0 | 0 | 0 |
| HDGF | P51858 | 1859052.8 | 449782.7 | 1133089.9 | 936175.7 | 0 |
| HDGF | P51858-2 | 122546.82 | 87586.77 | 70297.26 | 111816.695 | 0 |
| HDGFL2 | Q7Z4V5-2 | 88398.61 | 1457596.36 | 903763.26 | 1120947.4 | 0 |
| HDGFL2 | Q7Z4V5-3 | 88398.61 | 1457596.36 | 903763.26 | 1120947.4 | 0 |
| HDGFL3 | Q9Y3E1 | 103918.84 | 1505822.39 | 751571.7 | 1629782.8 | 0 |
| HDHD2 | Q9H0R4 | 0 | 126252.83 | 0 | 121685.2 | 0 |
| HDHD5 | Q9BXW7-2 | 0 | 124614.445 | 0 | 77301.81 | 0 |
| HDLBP | Q00341 | 531568.62 | 637793.34 | 913972.786 | 846144.23 | 0 |
| HEATR1 | Q9H583 | 0 | 98424.29 | 0 | 40235.55 | 0 |
| HEATR5A | Q86XA9-2 | 0 | 0 | 0 | 0 | 0 |
| HEBP1 | Q9NRV9 | 0 | 95254.57 | 0 | 0 | 0 |
| HEBP2 | Q9Y5Z4 | 604774.1 | 115578.18 | 0 | 163421.33 | 0 |
| HECTD1 | Q9ULT8 | 0 | 93536.45 | 0 | 0 | 0 |
| HELLS | Q9NRZ9-2 | 0 | 0 | 0 | 0 | 0 |
| HELZ | P42694-2 | 0 | 0 | 0 | 0 | 0 |
| HEPHL1 | Q6MZM0 | 0 | 0 | 0 | 0 | 0 |
| HERC4 | Q5GLZ8-2 | 0 | 63872.242 | 0 | 0 | 0 |
| HEXA | P06865 | 0 | 84927.22 | 0 | 61093.598 | 0 |
| HEXB | P07686 | 0 | 97171.766 | 0 | 129665.1 | 0 |
| HEXIM1 | O94992 | 0 | 0 | 0 | 0 | 0 |
| HGH1 | Q9BTY7 | 0 | 0 | 0 | 0 | 0 |
| HGS | O14964-2 | 0 | 0 | 0 | 0 | 0 |
| HGS | O14964 | 0 | 0 | 0 | 0 | 0 |
| HHATL | Q9HCP6 | 54702.27 | 0 | 0 | 0 | 0 |
| HIBADH | P31937 | 0 | 248182.17 | 0 | 233140.45 | 0 |
| HIBCH | Q6NVY1 | 0 | 100435.586 | 0 | 117044.945 | 0 |
| HIBCH | Q6NVY1-2 | 0 | 0 | 0 | 0 | 0 |
| HIC1 | Q14526-2 | 0 | 129326.405 | 0 | 0 | 0 |
| HIF1AN | Q9NWT6 | 0 | 0 | 0 | 0 | 0 |
| HIGD1A | Q9Y241 | 0 | 0 | 0 | 0 | 0 |
| HIGD2A | Q9BW72 | 0 | 0 | 0 | 0 | 0 |
| HIKESHI | Q53FT3 | 0 | 0 | 0 | 0 | 0 |

| Gene | ID | s1_11 | s1_12 | s1_13 | s1_14 | s1_15 |
| --- | --- | --- | --- | --- | --- | --- |
| HINT1 | P49773 | 596237.544 | 212810.588 | 628791.838 | 346018.024 | 0 |
| HINT2 | Q9BX68 | 0 | 113690.74 | 0 | 0 | 0 |
| HINT3 | Q9NQE9 | 0 | 0 | 0 | 0 | 0 |
| HIP1 | O00291-3 | 0 | 159945.04 | 164475.97 | 125886.375 | 0 |
| HK1 | P19367 | 50183.91 | 234883.297 | 368895.784 | 202122.383 | 0 |
| HK2 | P52789 | 0 | 0 | 0 | 0 | 0 |
| HLA-A | P04439-2 | 0 | 0 | 0 | 0 | 0 |
| HLA-B | P01889 | 0 | 0 | 0 | 0 | 0 |
| HLA-DRA | P01903 | 0 | 0 | 0 | 0 | 0 |
| HM13 | Q8TCT9-5 | 0 | 0 | 71902.48 | 33712.28 | 0 |
| HMBOX1 | Q6NT76-2 | 0 | 0 | 0 | 0 | 0 |
| HMBS | P08397-2 | 0 | 81967.69 | 0 | 81880.44 | 0 |
| HMCN1 | Q96RW7-2 | 0 | 33559.773 | 60989.599 | 24352.213 | 0 |
| HMCN2 | Q8NDA2-2 | 0 | 0 | 0 | 0 | 0 |
| HMCN2 | Q8NDA2 | 0 | 0 | 0 | 0 | 0 |
| HMG20A | Q9NP66 | 526656.6 | 174781.1 | 36118.832 | 256467.12 | 0 |
| HMG20B | Q9P0W2-2 | 0 | 0 | 0 | 0 | 0 |
| HMGA1 | P17096-3 | 0 | 0 | 0 | 0 | 0 |
| HMGA1 | P17096-2 | 0 | 0 | 0 | 0 | 0 |
| HMGA2 | P52926 | 0 | 0 | 0 | 0 | 0 |
| HMGA2 | P52926-2 | 0 | 42272.54 | 31839.326 | 0 | 0 |
| HMGB1 | P09429 | 564361.5 | 513847.097 | 510238.43 | 264361.2 | 0 |
| HMGB2 | P26583 | 0 | 890185.53 | 72846.2 | 0 | 0 |
| HMGB3 | O15347 | 632949.8 | 0 | 441093.84 | 0 | 0 |
| HMGCL | P35914 | 0 | 173647.98 | 195601.53 | 178526.45 | 0 |
| HMGCS1 | Q01581 | 0 | 0 | 0 | 78753.51 | 0 |
| HMGCS2 | P54868-2 | 0 | 0 | 0 | 0 | 0 |
| HMGN1 | P05114 | 0 | 0 | 0 | 0 | 0 |
| HMGN3 | Q15651 | 0 | 0 | 0 | 0 | 0 |
| HMGN5 | P82970 | 301446.8 | 72627.38 | 132078.38 | 68912.87 | 0 |
| HMGXB4 | Q9UGU5 | 0 | 0 | 0 | 0 | 0 |
| HMOX1 | P09601 | 0 | 0 | 0 | 0 | 0 |
| HMOX2 | P30519 | 0 | 165424.102 | 54576.342 | 163065.255 | 0 |
| HNMT | P50135 | 0 | 0 | 0 | 0 | 0 |
| HNRNPA0 | Q13151 | 10865721.5 | 4868006.77 | 7823962.36 | 5310233.2 | 75657.84 |
| HNRNPA1 | P09651 | 12982172 | 6027630 | 13065014 | 7385444.5 | 0 |
| HNRNPA1 | P09651-2 | 16449261 | 7793906.7 | 13717078.06 | 9336189.7 | 144607.75 |
| HNRNPA2B1 | P22626 | 18825359.8 | 9735142.7 | 12649726.59 | 10115817.04 | 115346.34 |
| HNRNPA3 | P51991 | 5615201.8 | 3629446.85 | 6785304.72 | 4611915.76 | 0 |
| HNRNPA3 | P51991-2 | 5597219.6 | 3250846.62 | 6608472.16 | 4110406.4 | 0 |
| HNRNPAB | Q99729-2 | 2192436.97 | 1508359.92 | 917785.525 | 2032630.96 | 0 |
| HNRNPC | P07910 | 18470041.5 | 4700653.8 | 15293334.62 | 5115944.4 | 98037.71 |
| HNRNPC | P07910-2 | 16344156.6 | 5986981.6 | 10940610 | 6225853.24 | 83880.78 |

| Gene | ID | s1_11 | s1_12 | s1_13 | s1_14 | s1_15 |
|---|---|---|---|---|---|---|
| HNRNPCL1 | O60812 | 8522907 | 1833465.6 | 8081163 | 2936719.2 | 0 |
| HNRNPD | Q14103-3 | 4306785.6 | 2490780.55 | 3925503.43 | 3267385.15 | 0 |
| HNRNPDL | O14979-2 | 978058 | 1009123.73 | 969117.87 | 824186.58 | 0 |
| HNRNPDL | O14979 | 208339.08 | 111930.43 | 124345.85 | 82601.68 | 0 |
| HNRNPF | P52597 | 4958835.36 | 2475256.43 | 4011499.21 | 4685443.58 | 0 |
| HNRNPH1 | P31943 | 7291775.3 | 3676606.7 | 6589685.66 | 6886231.4 | 0 |
| HNRNPH2 | P55795 | 3873106.5 | 2076064.36 | 3947954.88 | 4195614.24 | 0 |
| HNRNPH3 | P31942 | 2068208.56 | 1191783.66 | 2354381.34 | 2579643.6 | 0 |
| HNRNPH3 | P31942-2 | 0 | 148191.31 | 147151.27 | 312568.34 | 0 |
| HNRNPK | P61978-2 | 9295150.5 | 10402474.66 | 14545662 | 11784511.6 | 76430.44 |
| HNRNPK | P61978-3 | 9293233.5 | 10017675.8 | 16892004.04 | 11989674.6 | 76430.44 |
| HNRNPL | P14866 | 2160246.34 | 1068443.35 | 2241852.974 | 2012277.48 | 0 |
| HNRNPLL | Q8WVV9-4 | 42016.504 | 220843.76 | 316377.97 | 129694.25 | 0 |
| HNRNPM | P52272 | 8681989.1 | 2781454.56 | 6372289.3 | 5979952.6 | 0 |
| HNRNPM | P52272-2 | 0 | 652133.3 | 449706.62 | 492987.9 | 0 |
| HNRNPR | O43390 | 1702478.45 | 1293028.61 | 3145571.15 | 1885434.6 | 0 |
| HNRNPR | O43390-2 | 1648135.8 | 1296521.82 | 3321063.54 | 1927967.92 | 0 |
| HNRNPU | Q00839-2 | 1942503.1 | 2242989.2 | 5477877.44 | 3254883.9 | 0 |
| HNRNPU | Q00839 | 2099896.5 | 798248.1 | 706164.6 | 1745276.8 | 0 |
| HNRNPUL1 | Q9BUJ2-2 | 117205.97 | 504038.105 | 384829.474 | 567308.474 | 0 |
| HNRNPUL2 | Q1KMD3 | 959024.06 | 697831.9 | 762236.643 | 909918.51 | 0 |
| HOMER1 | Q86YM7-2 | 0 | 0 | 0 | 0 | 0 |
| HOMER3 | Q9NSC5-2 | 193958.48 | 75143.91 | 0 | 86661.02 | 0 |
| HOOK3 | Q86VS8 | 0 | 155105.88 | 0 | 174836.19 | 0 |
| HOXA10 | P31260 | 0 | 0 | 0 | 0 | 0 |
| HOXA11 | P31270 | 0 | 0 | 0 | 0 | 0 |
| HOXA13 | P31271 | 0 | 0 | 0 | 0 | 0 |
| HOXC11 | O43248 | 0 | 0 | 0 | 0 | 0 |
| HOXD12 | P35452 | 0 | 0 | 0 | 0 | 0 |
| HOXD13 | P35453 | 71837.89 | 202687.8 | 351817.896 | 344893.32 | 0 |
| HOXD9 | P28356 | 0 | 0 | 0 | 0 | 0 |
| HP | P00738 | 0 | 0 | 0 | 0 | 0 |
| HP1BP3 | Q5SSJ5 | 81801.516 | 377730.47 | 546237.664 | 493043.065 | 0 |
| HPF1 | Q9NWY4 | 0 | 112922.734 | 179077.31 | 150197.2 | 0 |
| HPGDS | O60760 | 0 | 0 | 0 | 0 | 0 |
| HPR | P00739-2 | 0 | 0 | 0 | 0 | 0 |
| HPRT1 | P00492 | 0 | 135124.69 | 0 | 157192.34 | 0 |
| HPSE2 | Q8WWQ2-3 | 0 | 0 | 0 | 0 | 0 |
| HPX | P02790 | 0 | 0 | 0 | 117811.25 | 0 |
| HRC | P23327 | 0 | 0 | 0 | 0 | 0 |
| HRG | P04196 | 0 | 0 | 0 | 0 | 0 |
| HRH2 | P25021-2 | 0 | 0 | 0 | 0 | 0 |
| HRNR | Q86YZ3 | 0 | 0 | 0 | 0 | 0 |

| Gene | ID | s1_11 | s1_12 | s1_13 | s1_14 | s1_15 |
|---|---|---|---|---|---|---|
| HS1BP3 | Q53T59 | 0 | 81556.82 | 0 | 0 | 0 |
| HS2ST1 | Q7LGA3 | 0 | 0 | 0 | 0 | 0 |
| HSBP1 | O75506 | 0 | 154542.05 | 47723.906 | 141111.66 | 0 |
| HSD17B10 | Q99714 | 1077064.92 | 1373186.42 | 1389025.754 | 1639452.944 | 0 |
| HSD17B11 | Q8NBQ5 | 0 | 0 | 0 | 0 | 0 |
| HSD17B12 | Q53GQ0 | 0 | 117512.336 | 382485.015 | 168982.673 | 0 |
| HSD17B4 | P51659 | 537274.134 | 533553.105 | 581976.834 | 419818.095 | 0 |
| HSD17B8 | Q92506 | 0 | 0 | 0 | 0 | 0 |
| HSD3B1 | P14060 | 0 | 0 | 0 | 0 | 0 |
| HSDL1 | Q3SXM5 | 0 | 0 | 0 | 0 | 0 |
| HSDL2 | Q6YN16 | 0 | 342007.88 | 0 | 305801.4 | 0 |
| HSDL2 | Q6YN16-2 | 0 | 0 | 0 | 0 | 0 |
| HSF1 | Q00613-2 | 0 | 0 | 0 | 0 | 0 |
| HSP90AA1 | P07900-2 | 2352241.73 | 1408236.6 | 2969659 | 1937171.53 | 0 |
| HSP90AA4P | Q58FG1 | 2340699.2 | 822394.5 | 2092304.6 | 1534816.4 | 0 |
| HSP90AB1 | P08238 | 3716690.58 | 1759479.13 | 4109073.58 | 2820159.08 | 0 |
| HSP90AB3P | Q58FF7 | 3430614.5 | 1186895.8 | 3205245 | 2200839.2 | 0 |
| HSP90AB4P | Q58FF6 | 380988.88 | 271292.2 | 958643.6 | 702714.2 | 0 |
| HSP90B1 | P14625 | 4077496.84 | 2931315.25 | 5821961.73 | 4046810.41 | 0 |
| HSPA12A | O43301 | 0 | 0 | 0 | 0 | 0 |
| HSPA12B | Q96MM6 | 0 | 145260.211 | 296141.174 | 175483.46 | 0 |
| HSPA13 | P48723 | 409711.38 | 197920.555 | 317843.702 | 188852.03 | 0 |
| HSPA14 | Q0VDF9 | 0 | 98829.17 | 0 | 113251.02 | 0 |
| HSPA1A | P0DMV8 | 1886200.597 | 1694546.354 | 2341101.93 | 1625503.034 | 0 |
| HSPA2 | P54652 | 2512705.98 | 567755.44 | 2199947.055 | 706561.707 | 89897.336 |
| HSPA4 | P34932 | 1122626.43 | 759022.26 | 1033528.064 | 948956.88 | 0 |
| HSPA4L | O95757 | 894850 | 377264.22 | 786687.4 | 504102.22 | 0 |
| HSPA5 | P11021 | 5452952.9 | 1584294.04 | 5937462.69 | 2225623.05 | 0 |
| HSPA6 | P17066 | 823892.75 | 144074.498 | 953623.13 | 366216.37 | 0 |
| HSPA8 | P11142 | 8375364.883 | 2113021.94 | 5927061.39 | 2738727.02 | 191969.08 |
| HSPA9 | P38646 | 1048818.4 | 452689.86 | 981751.946 | 523399.32 | 0 |
| HSPB1 | P04792 | 3955036.074 | 1493282.41 | 6117027.51 | 2451756.3 | 187522.231 |
| HSPB11 | Q9Y547 | 767511.7 | 201576.56 | 400341.6 | 242291.12 | 0 |
| HSPB2 | Q16082 | 0 | 116773.51 | 0 | 0 | 0 |
| HSPB3 | Q12988 | 0 | 0 | 0 | 0 | 0 |
| HSPB6 | O14558 | 0 | 0 | 0 | 0 | 0 |
| HSPB7 | Q9UBY9 | 54478.453 | 0 | 0 | 0 | 81612.31 |
| HSPB7 | Q9UBY9-2 | 54393.293 | 0 | 0 | 0 | 0 |
| HSPB8 | Q9UJY1 | 0 | 0 | 0 | 0 | 0 |
| HSPBP1 | Q9NZL4 | 0 | 283510.97 | 0 | 0 | 0 |
| HSPD1 | P10809 | 3786068.88 | 1833860.467 | 2418169.101 | 2295624.616 | 0 |
| HSPE1 | P61604 | 1511846.8 | 430174.62 | 881163.323 | 399662.84 | 0 |
| HSPG2 | P98160 | 316124.64 | 420455.73 | 700803.715 | 817594.91 | 250059.86 |

| Gene | ID | s1_11 | s1_12 | s1_13 | s1_14 | s1_15 |
|---|---|---|---|---|---|---|
| HSPH1 | Q92598-2 | 565043.2 | 367105.785 | 756768.97 | 391082.71 | 0 |
| HTATSF1 | O43719 | 267065.238 | 88089.38 | 0 | 91329.875 | 0 |
| HTD2 | P86397 | 0 | 0 | 0 | 0 | 0 |
| HTR5A | P47898 | 0 | 0 | 0 | 0 | 0 |
| HTRA2 | O43464-2 | 0 | 125284.01 | 0 | 155660.7 | 0 |
| HTT | P42858 | 0 | 0 | 0 | 0 | 0 |
| HUS1 | O60921-2 | 0 | 0 | 0 | 0 | 0 |
| HUWE1 | Q7Z6Z7-2 | 0 | 259734.47 | 274682.366 | 240536.69 | 0 |
| HYI | Q5T013-3 | 0 | 34288.02 | 0 | 0 | 0 |
| HYOU1 | Q9Y4L1 | 848315.898 | 952739.595 | 853926.17 | 1042826.085 | 0 |
| HYPK | Q9NX55 | 210971.86 | 0 | 0 | 0 | 0 |
| IAH1 | Q2TAA2-2 | 0 | 0 | 0 | 0 | 0 |
| IARS1 | P41252 | 382615.2 | 435120.06 | 640345.484 | 562306.677 | 0 |
| IARS2 | Q9NSE4 | 0 | 34128.523 | 0 | 54805.402 | 0 |
| IBA57 | Q5T440 | 0 | 51166.05 | 0 | 0 | 0 |
| ICMT | O60725 | 0 | 0 | 0 | 0 | 0 |
| ID1 | P41134-2 | 0 | 0 | 0 | 0 | 0 |
| IDE | P14735 | 0 | 0 | 0 | 0 | 0 |
| IDH1 | O75874 | 638270.7 | 392095.006 | 592541.71 | 556149.728 | 0 |
| IDH2 | P48735 | 2040273.275 | 933993.344 | 2166297.86 | 1230767.41 | 0 |
| IDH3A | P50213-2 | 0 | 0 | 0 | 0 | 0 |
| IDH3B | O43837-2 | 0 | 0 | 30405.299 | 0 | 0 |
| IDH3G | P51553 | 0 | 0 | 0 | 0 | 0 |
| IDI1 | Q13907-2 | 270607.12 | 422309.34 | 158728.03 | 328162.75 | 0 |
| IDI2 | Q9BXS1 | 0 | 0 | 0 | 0 | 0 |
| IDUA | P35475-2 | 0 | 0 | 0 | 0 | 0 |
| IER3IP1 | Q9Y5U9 | 0 | 0 | 0 | 0 | 0 |
| IFI16 | Q16666-2 | 0 | 0 | 0 | 0 | 0 |
| IFIT1 | P09914-2 | 0 | 0 | 0 | 0 | 0 |
| IFIT5 | Q13325 | 0 | 113072.5 | 0 | 87157.13 | 0 |
| IFITM1 | P13164 | 0 | 0 | 0 | 0 | 0 |
| IFT122 | Q9HBG6-3 | 0 | 0 | 0 | 0 | 0 |
| IFT122 | Q9HBG6-10 | 0 | 0 | 0 | 0 | 0 |
| IFT20 | Q8IY31-2 | 0 | 0 | 0 | 0 | 0 |
| IFT22 | Q9H7X7-2 | 0 | 78464.195 | 0 | 0 | 0 |
| IFT27 | Q9BW83-2 | 315003.9 | 260989.56 | 0 | 316494.38 | 0 |
| IFT57 | Q9NWB7 | 0 | 0 | 0 | 0 | 0 |
| IGBP1 | P78318 | 0 | 0 | 0 | 0 | 0 |
| IGDCC4 | Q8TDY8 | 0 | 0 | 0 | 0 | 0 |
| IGDCC4 | Q8TDY8-2 | 0 | 0 | 0 | 0 | 0 |
| IGF1R | P08069 | 0 | 0 | 0 | 0 | 0 |
| IGF2BP1 | Q9NZI8 | 4613946.28 | 1789424.19 | 4606560.2 | 2526113.93 | 0 |
| IGF2BP2 | Q9Y6M1-1 | 2155461.06 | 893328.1 | 1919147.79 | 1272479.74 | 0 |

| Gene | ID | s1_11 | s1_12 | s1_13 | s1_14 | s1_15 |
|---|---|---|---|---|---|---|
| IGF2BP3 | O00425 | 1703528.42 | 1206420.613 | 1538145.521 | 1562251.104 | 0 |
| IGF2R | P11717 | 0 | 220609.52 | 28316.088 | 220904.306 | 0 |
| IGFN1 | Q86VF2-5 | 0 | 0 | 0 | 0 | 0 |
| IGHA1 | P01876 | 0 | 0 | 0 | 0 | 0 |
| IGHA2 | P01877 | 0 | 0 | 0 | 0 | 0 |
| IGHG1 | P01857 | 0 | 276642.298 | 988495.74 | 0 | 0 |
| IGHG2 | P01859 | 0 | 121898.445 | 239303.68 | 0 | 0 |
| IGHG3 | P01860 | 0 | 0 | 52018.41 | 0 | 0 |
| IGHG4 | P01861 | 0 | 30472.414 | 68872.31 | 0 | 0 |
| IGHM | P01871 | 0 | 0 | 0 | 0 | 0 |
| IGHM | P01871-2 | 0 | 0 | 0 | 0 | 0 |
| IGHV1-18 | A0A0C4DH31 | 0 | 0 | 0 | 0 | 0 |
| IGHV1-24 | A0A0C4DH33 | 0 | 0 | 0 | 0 | 0 |
| IGHV1-46 | P01743 | 0 | 0 | 0 | 0 | 0 |
| IGHV1-69D | A0A0B4J2H0 | 0 | 0 | 0 | 0 | 0 |
| IGHV2-70D | A0A0C4DH43 | 0 | 0 | 0 | 0 | 0 |
| IGHV3-23 | P01764 | 0 | 0 | 0 | 0 | 0 |
| IGHV3-7 | P01780 | 0 | 0 | 0 | 0 | 0 |
| IGHV3-9 | P01782 | 0 | 0 | 0 | 0 | 0 |
| IGHV4-4 | A0A075B6R2 | 0 | 0 | 0 | 0 | 0 |
| IGHV4-61 | A0A0C4DH41 | 0 | 0 | 0 | 0 | 0 |
| IGHV5-10-1 | A0A0J9YXX1 | 0 | 0 | 0 | 0 | 0 |
| IGHV5-51 | A0A0C4DH38 | 0 | 0 | 0 | 0 | 0 |
| IGHV6-1 | A0A0B4J1U7 | 0 | 0 | 0 | 0 | 0 |
| IGKC | P01834 | 0 | 474147.91 | 2333323.225 | 0 | 0 |
| IGKV1-27 | A0A075B6S5 | 0 | 0 | 0 | 0 | 0 |
| IGKV1-39 | P01597 | 0 | 0 | 0 | 0 | 0 |
| IGKV1-6 | A0A0C4DH72 | 0 | 0 | 0 | 0 | 0 |
| IGKV1D-13 | A0A0B4J2D9 | 0 | 0 | 0 | 0 | 0 |
| IGKV1D-33 | P01593 | 0 | 0 | 0 | 0 | 0 |
| IGKV2-40 | A0A087WW87 | 0 | 0 | 0 | 0 | 0 |
| IGKV2D-24 | A0A075B6R9 | 0 | 0 | 0 | 0 | 0 |
| IGKV3-20 | P01619 | 0 | 0 | 0 | 0 | 0 |
| IGKV3-7 | A0A075B6H7 | 0 | 0 | 0 | 0 | 0 |
| IGKV3D-11 | A0A0A0MRZ8 | 0 | 0 | 0 | 0 | 0 |
| IGKV3D-20 | A0A0C4DH25 | 0 | 0 | 0 | 0 | 0 |
| IGKV4-1 | P06312 | 0 | 0 | 0 | 0 | 0 |
| IGLC2 | P0DOY2 | 0 | 0 | 0 | 0 | 0 |
| IGLC6 | P0CF74 | 0 | 0 | 0 | 0 | 0 |
| IGLL5 | B9A064 | 0 | 0 | 0 | 0 | 0 |
| IGLON5 | A6NGN9 | 0 | 128678.72 | 25876.188 | 158558.14 | 0 |
| IGLV1-40 | P01703 | 0 | 0 | 0 | 0 | 0 |
| IGLV1-47 | P01700 | 0 | 0 | 0 | 0 | 0 |

| Gene | ID | s1_11 | s1_12 | s1_13 | s1_14 | s1_15 |
|---|---|---|---|---|---|---|
| IGLV2-11 | P01706 | 0 | 0 | 0 | 0 | 0 |
| IGLV3-19 | P01714 | 0 | 0 | 0 | 0 | 0 |
| IGLV3-9 | A0A075B6K5 | 0 | 0 | 0 | 0 | 0 |
| IGLV6-57 | P01721 | 0 | 0 | 0 | 0 | 0 |
| IGSF1 | Q8N6C5-2 | 0 | 0 | 0 | 0 | 0 |
| IGSF22 | Q8N9C0-2 | 0 | 0 | 0 | 0 | 0 |
| IGSF3 | O75054-2 | 0 | 0 | 0 | 98199 | 0 |
| IGSF8 | Q969P0-3 | 0 | 0 | 0 | 0 | 0 |
| IGSF8 | Q969P0-2 | 0 | 0 | 0 | 0 | 0 |
| IK | Q13123 | 198750.255 | 316649.774 | 70963.05 | 362847.315 | 0 |
| IKBIP | Q70UQ0-4 | 0 | 0 | 0 | 0 | 0 |
| IKBIP | Q70UQ0-2 | 0 | 0 | 0 | 0 | 0 |
| IKBKG | Q9Y6K9-2 | 0 | 0 | 0 | 0 | 0 |
| IL17B | Q9UHF5 | 0 | 0 | 0 | 0 | 0 |
| IL1RN | P18510-2 | 0 | 0 | 0 | 0 | 0 |
| IL6ST | P40189-3 | 0 | 0 | 0 | 0 | 0 |
| ILF2 | Q12905 | 803319.564 | 1177887.346 | 2047205.244 | 1359603.45 | 0 |
| ILF3 | Q12906 | 1887330.3 | 2433713.5 | 2459677.88 | 2201580.47 | 0 |
| ILF3 | Q12906-7 | 733361.8 | 746055.94 | 668202 | 654360.83 | 0 |
| ILK | Q13418-2 | 0 | 54606.266 | 0 | 0 | 0 |
| ILKAP | Q9H0C8 | 0 | 100628.66 | 0 | 0 | 0 |
| ILVBL | A1L0T0 | 0 | 65830.22 | 32194.605 | 140113.726 | 0 |
| IMMT | Q16891-2 | 433301.866 | 231512.925 | 249514.024 | 340166.602 | 164095.64 |
| IMMT | Q16891-3 | 151843.7 | 178100.28 | 216735.7 | 151305.1 | 164095.64 |
| IMMT | Q16891 | 53124 | 53412.14 | 32778.32 | 52085.31 | 0 |
| IMP3 | Q9NV31 | 0 | 0 | 0 | 0 | 0 |
| IMP4 | Q96G21 | 0 | 0 | 0 | 0 | 0 |
| IMPA1 | P29218-3 | 0 | 0 | 0 | 0 | 0 |
| IMPA2 | O14732-2 | 0 | 0 | 0 | 0 | 0 |
| IMPACT | Q9P2X3 | 0 | 0 | 0 | 0 | 0 |
| IMPDH2 | P12268 | 327441.6 | 322440.184 | 396635.088 | 351513.52 | 0 |
| INA | Q16352 | 57162.19 | 257796.48 | 688210.676 | 506573.73 | 0 |
| INF2 | Q27J81-2 | 0 | 53601.605 | 18061.607 | 71964.99 | 0 |
| ING1 | Q9UK53-2 | 0 | 28659.887 | 0 | 40677.465 | 0 |
| ING3 | Q9NXR8 | 0 | 0 | 0 | 0 | 0 |
| INMT | O95050-2 | 0 | 0 | 0 | 0 | 0 |
| INO80B | Q9C086 | 0 | 0 | 0 | 0 | 0 |
| INPP1 | P49441 | 0 | 0 | 0 | 0 | 0 |
| INPP4A | Q96PE3-2 | 0 | 77942.95 | 0 | 0 | 0 |
| INPP4B | O15327 | 0 | 0 | 0 | 0 | 0 |
| INPP5A | Q14642 | 0 | 0 | 0 | 0 | 0 |
| INPPL1 | O15357 | 0 | 142414.07 | 38452.168 | 124765.58 | 0 |
| INPPL1 | O15357-2 | 0 | 0 | 0 | 0 | 0 |

| Gene | ID | s1_11 | s1_12 | s1_13 | s1_14 | s1_15 |
| --- | --- | --- | --- | --- | --- | --- |
| INTS1 | Q8N201 | 0 | 0 | 0 | 0 | 0 |
| INTS10 | Q9NVR2 | 0 | 0 | 0 | 0 | 0 |
| INTS11 | Q5TA45-2 | 0 | 0 | 0 | 0 | 0 |
| INTS12 | Q96CB8 | 0 | 0 | 0 | 0 | 0 |
| INTS2 | Q9H0H0 | 0 | 0 | 0 | 0 | 0 |
| INTS3 | Q68E01-2 | 0 | 104131.87 | 0 | 95826.35 | 0 |
| INTS4 | Q96HW7 | 0 | 0 | 0 | 0 | 0 |
| INTS4 | Q96HW7-3 | 0 | 0 | 0 | 0 | 0 |
| INTS5 | Q6P9B9 | 0 | 0 | 0 | 0 | 0 |
| INTS6 | Q9UL03-3 | 0 | 0 | 0 | 0 | 0 |
| INTS7 | Q9NVH2-2 | 0 | 0 | 0 | 0 | 0 |
| INTS8 | Q75QN2-2 | 0 | 0 | 0 | 0 | 0 |
| INTS9 | Q9NV88-2 | 0 | 0 | 0 | 0 | 0 |
| IPO11 | Q9UI26-2 | 0 | 0 | 0 | 0 | 0 |
| IPO4 | Q8TEX9-2 | 0 | 98928.766 | 9176.569 | 83169.44 | 0 |
| IPO5 | O00410 | 407675.34 | 422996.94 | 485196.404 | 443550.603 | 0 |
| IPO5 | O00410-3 | 0 | 0 | 64970.434 | 41377.543 | 0 |
| IPO7 | O95373 | 141028.08 | 153734.08 | 233891.301 | 201277.6 | 0 |
| IPO8 | O15397 | 0 | 136189.2 | 0 | 0 | 0 |
| IPO8 | O15397-2 | 0 | 0 | 0 | 0 | 0 |
| IPO9 | Q96P70 | 552583.9 | 405955.47 | 733341.537 | 470770.402 | 0 |
| IQCD | Q96DY2-2 | 30887.125 | 0 | 22344.994 | 0 | 0 |
| IQGAP1 | P46940 | 152821.94 | 439834.853 | 533970.286 | 584810.71 | 0 |
| IQGAP2 | Q13576 | 0 | 156883.551 | 47836.69 | 127384.016 | 0 |
| IQGAP3 | Q86VI3 | 0 | 0 | 0 | 0 | 0 |
| IQSEC1 | Q6DN90-2 | 0 | 0 | 0 | 0 | 0 |
| IQSEC1 | Q6DN90-3 | 0 | 0 | 0 | 0 | 0 |
| IREB2 | P48200 | 0 | 0 | 0 | 0 | 0 |
| IRF2BP1 | Q8IU81 | 54025.344 | 162815.626 | 64282.137 | 134117.519 | 0 |
| IRF2BP2 | Q7Z5L9-2 | 54485.027 | 37431.883 | 212324.78 | 39034.266 | 0 |
| IRF2BPL | Q9H1B7 | 299462.2 | 239349.466 | 616210.82 | 420879.787 | 0 |
| IRF3 | Q14653 | 0 | 0 | 0 | 0 | 0 |
| IRGQ | Q8WZA9 | 394026.4 | 517610.62 | 418014.97 | 495001.84 | 0 |
| ISCA2 | Q86U28 | 0 | 0 | 0 | 0 | 0 |
| ISCU | Q9H1K1-2 | 0 | 0 | 0 | 0 | 0 |
| ISG15 | P05161 | 0 | 143641.47 | 0 | 149924.92 | 0 |
| ISLR | O14498 | 0 | 0 | 0 | 0 | 0 |
| ISOC1 | Q96CN7 | 0 | 201174.28 | 284798.3 | 197621.8 | 0 |
| ISOC2 | Q96AB3 | 0 | 192168.36 | 0 | 105898.445 | 0 |
| ISOC2 | Q96AB3-2 | 0 | 0 | 0 | 0 | 0 |
| IST1 | P53990 | 0 | 160765.17 | 0 | 116172.9 | 0 |
| IST1 | P53990-2 | 0 | 0 | 0 | 0 | 0 |
| ISY1 | Q9ULR0-1 | 0 | 0 | 0 | 0 | 0 |

| Gene | ID | s1_11 | s1_12 | s1_13 | s1_14 | s1_15 |
|---|---|---|---|---|---|---|
| ISYNA1 | Q9NPH2-2 | 928127.75 | 583589.845 | 1319339.689 | 718470.624 | 0 |
| ITCH | Q96J02-2 | 0 | 0 | 0 | 0 | 0 |
| ITGA1 | P56199 | 0 | 0 | 0 | 0 | 0 |
| ITGA10 | O75578 | 0 | 0 | 0 | 0 | 0 |
| ITGA2 | P17301 | 0 | 0 | 0 | 30245.555 | 0 |
| ITGA2B | P08514-3 | 0 | 0 | 0 | 0 | 0 |
| ITGA4 | P13612 | 0 | 0 | 0 | 0 | 0 |
| ITGA5 | P08648 | 0 | 243882.056 | 269862.118 | 280375.898 | 0 |
| ITGA6 | P23229-2 | 0 | 0 | 0 | 0 | 0 |
| ITGA7 | Q13683-10 | 0 | 0 | 0 | 0 | 0 |
| ITGA7 | Q13683-3 | 0 | 0 | 0 | 0 | 0 |
| ITGA7 | Q13683-7 | 0 | 0 | 0 | 0 | 0 |
| ITGA8 | P53708 | 0 | 0 | 0 | 0 | 0 |
| ITGA9 | Q13797 | 0 | 0 | 0 | 0 | 0 |
| ITGAM | P11215-2 | 0 | 0 | 0 | 0 | 0 |
| ITGAV | P06756-3 | 0 | 207455.76 | 327349.782 | 258806.982 | 0 |
| ITGAV | P06756-2 | 0 | 0 | 0 | 0 | 0 |
| ITGB1 | P05556 | 361775.66 | 386268.03 | 438879.22 | 485178.53 | 0 |
| ITGB1 | P05556-2 | 0 | 47823.13 | 112357.82 | 78053.76 | 0 |
| ITGB1BP2 | Q9UKP3-2 | 0 | 0 | 0 | 0 | 0 |
| ITGB2 | P05107 | 0 | 0 | 0 | 0 | 0 |
| ITGB3 | P05106-2 | 0 | 0 | 0 | 0 | 0 |
| ITGB3BP | Q13352-2 | 0 | 0 | 0 | 0 | 0 |
| ITGB5 | P18084 | 0 | 96783.57 | 0 | 122145.58 | 0 |
| ITGB7 | P26010 | 0 | 0 | 0 | 0 | 0 |
| ITIH1 | P19827 | 295451.9 | 168414.54 | 356513.05 | 263686.688 | 0 |
| ITIH2 | P19823 | 948093.52 | 383590.32 | 524524.042 | 686507.387 | 0 |
| ITIH3 | Q06033-2 | 0 | 0 | 0 | 0 | 0 |
| ITIH4 | Q14624 | 0 | 0 | 0 | 0 | 0 |
| ITIH4 | Q14624-2 | 0 | 0 | 0 | 0 | 0 |
| ITIH5 | Q86UX2-2 | 0 | 0 | 0 | 0 | 0 |
| ITM2B | Q9Y287-2 | 0 | 0 | 0 | 0 | 0 |
| ITM2B | Q9Y287 | 0 | 0 | 0 | 0 | 0 |
| ITM2C | Q9NQX7-2 | 0 | 0 | 0 | 0 | 0 |
| ITPA | Q9BY32 | 0 | 146379.02 | 358667.62 | 173864.83 | 0 |
| ITPA | Q9BY32-2 | 0 | 0 | 41728.76 | 38181.42 | 0 |
| ITPK1 | Q13572-2 | 0 | 0 | 0 | 0 | 0 |
| ITPKA | P23677 | 41216.02 | 0 | 0 | 0 | 0 |
| ITPR1 | Q14643-2 | 0 | 0 | 0 | 0 | 0 |
| ITPR2 | Q14571 | 0 | 0 | 0 | 0 | 0 |
| ITPR3 | Q14573 | 0 | 0 | 0 | 0 | 0 |
| ITPRIP | Q8IWB1 | 0 | 0 | 0 | 0 | 0 |
| ITSN1 | Q15811-10 | 0 | 18618.121 | 29866.68 | 0 | 0 |

| Gene | ID | s1_11 | s1_12 | s1_13 | s1_14 | s1_15 |
|---|---|---|---|---|---|---|
| IVD | P26440 | 0 | 114817.82 | 0 | 118778.734 | 0 |
| IVD | P26440-2 | 0 | 0 | 0 | 0 | 0 |
| IVL | P07476 | 0 | 0 | 0 | 0 | 0 |
| IWS1 | Q96ST2 | 0 | 140792.16 | 0 | 137656.38 | 0 |
| IWS1 | Q96ST2-2 | 0 | 0 | 0 | 0 | 0 |
| JAGN1 | Q8N5M9 | 0 | 0 | 0 | 0 | 0 |
| JAM3 | Q9BX67-2 | 0 | 176721.55 | 0 | 168673 | 0 |
| JCAD | Q9P266 | 0 | 0 | 0 | 0 | 0 |
| JCHAIN | P01591 | 0 | 0 | 0 | 0 | 0 |
| JMJD6 | Q6NYC1-2 | 0 | 0 | 0 | 0 | 0 |
| JPH1 | Q9HDC5 | 0 | 0 | 0 | 0 | 0 |
| JPH2 | Q9BR39 | 39909.67 | 0 | 0 | 0 | 0 |
| JPT1 | Q9UK76 | 46042.4 | 0 | 0 | 41994.03 | 0 |
| JPT2 | Q9H910-3 | 0 | 0 | 0 | 0 | 0 |
| JSRP1 | Q96MG2 | 0 | 0 | 0 | 0 | 0 |
| JUN | P05412 | 0 | 0 | 0 | 0 | 0 |
| JUND | P17535 | 0 | 33872.598 | 0 | 0 | 0 |
| JUP | P14923 | 201189.67 | 135850.78 | 225735.57 | 170802.61 | 122130.713 |
| KANK1 | Q14678-2 | 0 | 0 | 0 | 0 | 0 |
| KANK2 | Q63ZY3-2 | 0 | 90199.82 | 11872.199 | 98050.473 | 0 |
| KANK2 | Q63ZY3-3 | 0 | 54234.008 | 66881.63 | 0 | 0 |
| KANK4 | Q5T7N3 | 0 | 0 | 0 | 0 | 0 |
| KANSL1 | Q7Z3B3 | 0 | 0 | 0 | 0 | 0 |
| KARS1 | Q15046 | 312547.97 | 375663.8 | 320767.38 | 238968.8 | 0 |
| KARS1 | Q15046-2 | 0 | 31083.283 | 48078.08 | 0 | 0 |
| KAT7 | O95251-5 | 0 | 114580.234 | 0 | 0 | 0 |
| KAT7 | O95251-2 | 0 | 0 | 0 | 0 | 0 |
| KAT8 | Q9H7Z6-2 | 0 | 0 | 0 | 0 | 0 |
| KBTBD11 | O94819 | 0 | 0 | 0 | 0 | 0 |
| KCMF1 | Q9P0J7 | 0 | 106229.996 | 37329.45 | 63269.812 | 0 |
| KCNIP3 | Q9Y2W7-2 | 0 | 0 | 0 | 0 | 0 |
| KCNJ11 | Q14654-2 | 0 | 0 | 0 | 0 | 0 |
| KCNMA1 | Q12791-2 | 0 | 0 | 0 | 0 | 0 |
| KCNQ1 | P51787-2 | 0 | 0 | 0 | 0 | 0 |
| KCT2 | Q8NC54 | 0 | 0 | 0 | 0 | 0 |
| KCTD1 | Q719H9 | 0 | 0 | 0 | 0 | 0 |
| KCTD12 | Q96CX2 | 983776.5 | 1681193.57 | 3752293.484 | 2094911.41 | 0 |
| KCTD15 | Q96SI1 | 0 | 0 | 0 | 0 | 0 |
| KDELR1 | P24390 | 0 | 131434.84 | 162514.58 | 245369.445 | 0 |
| KDELR1 | P24390-2 | 0 | 0 | 0 | 0 | 0 |
| KDELR2 | P33947 | 0 | 0 | 0 | 0 | 0 |
| KDM1A | O60341-2 | 0 | 117302.34 | 487886.25 | 97513.01 | 0 |
| KDM1A | O60341 | 59126.484 | 54988.242 | 52009.42 | 67850.97 | 0 |

| Gene | ID | s1_11 | s1_12 | s1_13 | s1_14 | s1_15 |
|---|---|---|---|---|---|---|
| KDM3B | Q7LBC6 | 431226.285 | 318027.007 | 460680.22 | 226885 | 0 |
| KDSR | Q06136 | 0 | 0 | 0 | 0 | 0 |
| KERA | O60938 | 0 | 0 | 0 | 0 | 0 |
| KHDRBS1 | Q07666 | 1372936.34 | 1094563.62 | 1260981.53 | 1995747.91 | 0 |
| KHDRBS3 | O75525-2 | 0 | 0 | 0 | 0 | 0 |
| KHNYN | O15037 | 0 | 0 | 0 | 0 | 0 |
| KHSRP | Q92945 | 740211.17 | 528854.27 | 1507384.8 | 563137.335 | 0 |
| KIAA0100 | Q14667-2 | 0 | 0 | 0 | 0 | 0 |
| KIAA1217 | Q5T5P2-10 | 0 | 0 | 0 | 0 | 0 |
| KIAA1671 | Q9BY89 | 0 | 0 | 0 | 0 | 0 |
| KIAA2013 | Q8IYS2-2 | 0 | 0 | 0 | 0 | 0 |
| KIDINS220 | Q9ULH0-3 | 0 | 0 | 0 | 0 | 0 |
| KIF11 | P52732 | 0 | 0 | 0 | 0 | 0 |
| KIF15 | Q9NS87-4 | 0 | 0 | 0 | 0 | 0 |
| KIF1B | O60333-2 | 0 | 0 | 0 | 0 | 0 |
| KIF20A | O95235 | 0 | 0 | 0 | 0 | 0 |
| KIF20A | O95235-2 | 0 | 0 | 0 | 0 | 0 |
| KIF20B | Q96Q89-3 | 0 | 0 | 0 | 0 | 0 |
| KIF20B | Q96Q89-2 | 0 | 0 | 0 | 0 | 0 |
| KIF23 | Q02241-2 | 0 | 0 | 0 | 0 | 0 |
| KIF2A | O00139-1 | 0 | 0 | 0 | 0 | 0 |
| KIF3B | O15066 | 0 | 0 | 0 | 0 | 0 |
| KIF4A | O95239 | 0 | 0 | 0 | 0 | 0 |
| KIF5B | P33176 | 388457.45 | 313959.754 | 420874.31 | 427257.49 | 0 |
| KIF5C | O60282 | 391468.03 | 329230.72 | 559246.25 | 489142.06 | 0 |
| KIFBP | Q96EK5 | 0 | 0 | 0 | 0 | 0 |
| KIN | O60870-2 | 0 | 0 | 0 | 0 | 0 |
| KIRREL1 | Q96J84-2 | 0 | 0 | 36516.203 | 0 | 0 |
| KLC1 | Q07866-10 | 256887.58 | 167233.05 | 300744.53 | 185421.633 | 0 |
| KLC1 | Q07866-3 | 256895.67 | 118524.92 | 300754 | 142494.23 | 0 |
| KLC1 | Q07866-6 | 256895.67 | 118524.92 | 300754 | 142494.23 | 0 |
| KLC4 | Q9NSK0-3 | 212385.23 | 149323.23 | 258946.75 | 130660.336 | 0 |
| KLHDC8B | Q8IXV7 | 0 | 0 | 0 | 0 | 0 |
| KLHL31 | Q9H511 | 0 | 0 | 0 | 0 | 0 |
| KLHL40 | Q2TBA0 | 45539.02 | 0 | 0 | 0 | 0 |
| KLHL41 | O60662-2 | 0 | 185623.92 | 395833.25 | 139801.03 | 0 |
| KLHL41 | O60662 | 226435.004 | 69617.7 | 72491.3 | 42285.895 | 109521.32 |
| KMT2A | Q03164-2 | 0 | 0 | 0 | 0 | 0 |
| KMT2C | Q8NEZ4-2 | 0 | 0 | 0 | 0 | 0 |
| KNG1 | P01042-2 | 0 | 0 | 0 | 0 | 0 |
| KNOP1 | Q1ED39 | 0 | 0 | 0 | 0 | 0 |
| KNTC1 | P50748 | 0 | 0 | 0 | 0 | 0 |
| KPNA1 | P52294 | 0 | 250739.366 | 0 | 171780.53 | 0 |

| Gene | ID | s1_11 | s1_12 | s1_13 | s1_14 | s1_15 |
|---|---|---|---|---|---|---|
| KPNA2 | P52292 | 0 | 98626.45 | 0 | 0 | 0 |
| KPNA3 | O00505 | 0 | 165732.22 | 0 | 100364.81 | 0 |
| KPNA4 | O00629 | 0 | 419051.75 | 437284.848 | 286394.03 | 0 |
| KPNA6 | O60684 | 0 | 205741.78 | 0 | 165990.81 | 0 |
| KPNB1 | Q14974 | 490442.62 | 616720.4 | 713286.01 | 686696.003 | 0 |
| KPNB1 | Q14974-2 | 0 | 0 | 0 | 0 | 0 |
| KPRP | Q5T749 | 0 | 0 | 0 | 0 | 0 |
| KPTN | Q9Y664 | 0 | 0 | 0 | 0 | 0 |
| KRAS | P01116-2 | 0 | 213802.31 | 0 | 205556.03 | 0 |
| KRI1 | Q8N9T8 | 0 | 0 | 0 | 0 | 0 |
| KRR1 | Q13601-2 | 0 | 0 | 0 | 0 | 0 |
| KRT1 | P04264 | 14919680.67 | 2620113.85 | 2556179.18 | 3461060.38 | 7693240.1 |
| KRT10 | P13645 | 10538561.58 | 1343641.69 | 1129161 | 1754332.54 | 2693143.82 |
| KRT13 | P13646-3 | 894226.94 | 362461.65 | 107161.875 | 129087.52 | 624171.49 |
| KRT13 | P13646 | 0 | 31887.533 | 48640.742 | 0 | 83313.055 |
| KRT14 | P02533 | 1992283.965 | 313595.85 | 265209.864 | 389852.825 | 1148984.99 |
| KRT15 | O77727 | 1071188 | 110966.55 | 0 | 151352.03 | 604749.75 |
| KRT15 | P19012 | 0 | 312660.17 | 45448.184 | 0 | 0 |
| KRT16 | P08779 | 1179641.907 | 256158.25 | 188013.783 | 153273 | 848723.43 |
| KRT17 | Q04695 | 604406.86 | 109900.796 | 85184.715 | 0 | 140164.577 |
| KRT18 | P05783 | 0 | 71455.484 | 83648.18 | 0 | 0 |
| KRT19 | P08727 | 37401.766 | 213672.63 | 143913.485 | 116963.783 | 0 |
| KRT2 | P35908 | 37426572.83 | 1416844.86 | 1442601.91 | 2234781.4 | 4754996 |
| KRT23 | Q9C075-2 | 0 | 0 | 0 | 0 | 0 |
| KRT23 | Q9C075 | 0 | 0 | 0 | 0 | 0 |
| KRT3 | P12035 | 13052609 | 827709.75 | 0 | 1053602.4 | 0 |
| KRT31 | Q15323 | 0 | 851905.4 | 0 | 0 | 239749.47 |
| KRT32 | Q14532 | 0 | 0 | 0 | 0 | 0 |
| KRT33A | O76009 | 0 | 0 | 0 | 0 | 0 |
| KRT33B | Q14525 | 0 | 0 | 0 | 0 | 0 |
| KRT34 | O76011 | 0 | 86394.266 | 0 | 0 | 0 |
| KRT35 | Q92764 | 0 | 53087.99 | 0 | 0 | 0 |
| KRT36 | O76013 | 0 | 0 | 0 | 0 | 0 |
| KRT4 | P19013 | 17962458 | 683781.06 | 141894.03 | 3731014.2 | 0 |
| KRT5 | P13647 | 12961495.08 | 965334.24 | 1620340.64 | 1721365.77 | 3537606.94 |
| KRT6A | P02538 | 10945620.77 | 953435.355 | 1551335.39 | 1623176.93 | 3961699.1 |
| KRT6B | P04259 | 10366067.71 | 988547.58 | 1234569.35 | 1548558.24 | 3499116.24 |
| KRT6C | P48668 | 10140726.83 | 856476.16 | 1455488.65 | 1362743.99 | 3352112.2 |
| KRT7 | P08729 | 682614.56 | 322557.34 | 323444.6 | 0 | 0 |
| KRT71 | Q3SY84 | 0 | 0 | 0 | 0 | 0 |
| KRT72 | Q14CN4-2 | 0 | 0 | 0 | 0 | 0 |
| KRT73 | Q86Y46 | 0 | 0 | 0 | 0 | 0 |
| KRT76 | Q01546 | 12304790 | 723073.6 | 0 | 1049209 | 0 |

| Gene | ID | s1_11 | s1_12 | s1_13 | s1_14 | s1_15 |
|---|---|---|---|---|---|---|
| KRT77 | Q7Z794 | 292363.44 | 0 | 0 | 0 | 79651.47 |
| KRT78 | Q8N1N4 | 1080563.6 | 128271.125 | 0 | 0 | 0 |
| KRT79 | Q5XKE5 | 26299560 | 787853.94 | 1392550.1 | 1389916.6 | 1632955 |
| KRT8 | P05787-2 | 645798.1 | 725357.5 | 541422.92 | 5272937.72 | 0 |
| KRT80 | Q6KB66-2 | 13472332 | 0 | 0 | 0 | 0 |
| KRT81 | Q14533 | 0 | 684956.4 | 0 | 0 | 0 |
| KRT82 | Q9NSB4 | 0 | 0 | 0 | 0 | 0 |
| KRT83 | P78385 | 0 | 0 | 0 | 0 | 0 |
| KRT84 | Q9NSB2 | 0 | 0 | 0 | 0 | 0 |
| KRT85 | P78386 | 0 | 270548.44 | 0 | 0 | 0 |
| KRT86 | O43790 | 0 | 0 | 0 | 0 | 0 |
| KRT9 | P35527 | 6402256.43 | 1582702.76 | 941932.25 | 1992073.97 | 2526000.3 |
| KRTCAP2 | Q8N6L1-2 | 0 | 0 | 0 | 0 | 0 |
| KTN1 | Q86UP2-2 | 207412.92 | 158406.403 | 274310.007 | 191446.367 | 0 |
| KYAT3 | Q6YP21-3 | 0 | 0 | 0 | 119745.79 | 0 |
| L1CAM | P32004-2 | 0 | 97292.91 | 0 | 0 | 0 |
| L1TD1 | Q5T7N2 | 43168.965 | 26101.316 | 0 | 0 | 0 |
| L2HGDH | Q9H9P8 | 0 | 0 | 0 | 0 | 0 |
| L3HYPDH | Q96EM0 | 0 | 0 | 0 | 0 | 0 |
| L3MBTL3 | Q96JM7-2 | 0 | 0 | 0 | 0 | 0 |
| LACTB | P83111 | 0 | 0 | 0 | 0 | 0 |
| LACTB | P83111-2 | 0 | 0 | 0 | 0 | 0 |
| LACTB2 | Q53H82 | 0 | 0 | 0 | 0 | 0 |
| LAMA1 | P25391 | 0 | 0 | 0 | 0 | 0 |
| LAMA2 | P24043 | 53728 | 0 | 0 | 0 | 0 |
| LAMA4 | Q16363-2 | 42569.05 | 43537.57 | 66623.04 | 191419.384 | 0 |
| LAMA5 | O15230 | 0 | 0 | 0 | 0 | 0 |
| LAMB1 | P07942 | 58391.805 | 228249.233 | 204920.644 | 309753.25 | 0 |
| LAMB2 | P55268 | 46454.586 | 143814.87 | 41152.75 | 154981.1 | 0 |
| LAMC1 | P11047 | 47918.516 | 164806.375 | 107419.776 | 122573.33 | 0 |
| LAMP1 | P11279 | 0 | 349340.22 | 449410.75 | 384205.16 | 0 |
| LAMP1 | P11279-2 | 0 | 0 | 0 | 0 | 0 |
| LAMP2 | P13473-2 | 0 | 299857.6 | 291778.854 | 278657.12 | 0 |
| LAMTOR1 | Q6IAA8 | 0 | 19938.824 | 0 | 75553.67 | 0 |
| LAMTOR2 | Q9Y2Q5 | 0 | 333613.44 | 0 | 260881.94 | 0 |
| LAMTOR2 | Q9Y2Q5-2 | 0 | 0 | 0 | 0 | 0 |
| LAMTOR3 | Q9UHA4 | 0 | 0 | 0 | 0 | 0 |
| LAMTOR4 | Q0VGL1 | 0 | 0 | 0 | 0 | 0 |
| LAMTOR5 | O43504 | 0 | 167761.55 | 0 | 140089.78 | 0 |
| LANCL1 | O43813 | 0 | 407419.62 | 286426.53 | 337458.97 | 0 |
| LANCL2 | Q9NS86 | 0 | 104785.71 | 0 | 70977.27 | 0 |
| LAP3 | P28838-2 | 146736.88 | 185714.88 | 228565.83 | 168866.03 | 0 |
| LAP3 | P28838 | 0 | 18771.9 | 31553.111 | 0 | 0 |

| Gene | ID | s1_11 | s1_12 | s1_13 | s1_14 | s1_15 |
|---|---|---|---|---|---|---|
| LARP1 | Q6PKG0 | 58325.332 | 248300.33 | 258330.097 | 242779.635 | 0 |
| LARP4 | Q71RC2-4 | 0 | 0 | 0 | 0 | 0 |
| LARP4B | Q92615 | 0 | 0 | 0 | 0 | 0 |
| LARP6 | Q9BRS8-2 | 0 | 0 | 0 | 0 | 0 |
| LARP7 | Q4G0J3-3 | 0 | 57690.652 | 0 | 0 | 0 |
| LARS1 | Q9P2J5 | 284551.25 | 255368.05 | 440952 | 281443.16 | 0 |
| LARS1 | Q9P2J5-2 | 0 | 51596.82 | 84300.949 | 29022.227 | 0 |
| LAS1L | Q9Y4W2-2 | 0 | 0 | 0 | 0 | 0 |
| LASP1 | Q14847 | 247504.03 | 133076.18 | 147681.39 | 0 | 0 |
| LBH | Q53QV2 | 0 | 0 | 0 | 0 | 0 |
| LBR | Q14739 | 0 | 0 | 113900.23 | 0 | 0 |
| LCMT1 | Q9UIC8-2 | 0 | 0 | 0 | 90165.17 | 0 |
| LCN1 | P31025 | 0 | 0 | 0 | 0 | 0 |
| LCN2 | P80188 | 0 | 0 | 0 | 0 | 0 |
| LCP1 | P13796 | 0 | 195201.66 | 386379.1 | 283630.94 | 0 |
| LDAH | Q9H6V9-2 | 0 | 0 | 0 | 0 | 0 |
| LDB1 | Q86U70-2 | 65165.637 | 49969.69 | 81506.381 | 288276.558 | 0 |
| LDB3 | O75112-2 | 390560.35 | 265964.39 | 58895.484 | 59795.7 | 307678.86 |
| LDB3 | O75112-6 | 288120.97 | 79531.28 | 51730.18 | 59795.7 | 219749.56 |
| LDB3 | O75112-4 | 90023.16 | 173211.97 | 0 | 0 | 50046.14 |
| LDHA | P00338 | 1023276.234 | 974551.08 | 1437343.086 | 1073951.408 | 0 |
| LDHB | P07195 | 1628942.4 | 1654841.929 | 2325017.27 | 1672587.356 | 0 |
| LDHD | Q86WU2-2 | 0 | 0 | 0 | 0 | 0 |
| LEF1 | Q9UJU2-5 | 0 | 0 | 0 | 0 | 0 |
| LEMD2 | Q8NC56 | 0 | 0 | 44453.324 | 0 | 0 |
| LEMD3 | Q9Y2U8 | 85020.37 | 0 | 68688.18 | 144808.219 | 0 |
| LENG8 | Q96PV6 | 0 | 0 | 0 | 0 | 0 |
| LEO1 | Q8WVC0-2 | 0 | 0 | 0 | 0 | 0 |
| LETM1 | O95202 | 0 | 145926.42 | 430547.36 | 117594.93 | 0 |
| LGALS1 | P09382 | 1307393.77 | 2988537.802 | 8794900.4 | 6023584.94 | 147378.84 |
| LGALS3 | P17931 | 0 | 0 | 0 | 0 | 0 |
| LGALS3BP | Q08380 | 0 | 0 | 0 | 0 | 0 |
| LGALS7 | P47929 | 0 | 0 | 0 | 0 | 48781.984 |
| LGALS9 | O00182-2 | 0 | 0 | 0 | 0 | 0 |
| LGALSL | Q3ZCW2 | 0 | 0 | 0 | 0 | 0 |
| LGMN | Q99538-2 | 0 | 0 | 0 | 0 | 0 |
| LGR4 | Q9BXB1-2 | 0 | 0 | 0 | 0 | 0 |
| LHPP | Q9H008 | 0 | 85447.516 | 0 | 95181.62 | 0 |
| LHPP | Q9H008-2 | 0 | 0 | 0 | 0 | 0 |
| LHX9 | Q9NQ69-2 | 0 | 0 | 0 | 0 | 0 |
| LIG1 | P18858-2 | 0 | 0 | 0 | 0 | 0 |
| LIG3 | P49916-3 | 0 | 253103.296 | 0 | 211067.2 | 0 |
| LIMA1 | Q9UHB6-2 | 0 | 149692.4 | 0 | 0 | 0 |

| Gene | ID | s1_11 | s1_12 | s1_13 | s1_14 | s1_15 |
|---|---|---|---|---|---|---|
| LIMCH1 | Q9UPQ0-10 | 0 | 0 | 0 | 0 | 0 |
| LIMCH1 | Q9UPQ0-3 | 0 | 0 | 0 | 0 | 0 |
| LIMD1 | Q9UGP4 | 0 | 0 | 0 | 0 | 0 |
| LIMD2 | Q9BT23 | 0 | 0 | 0 | 0 | 0 |
| LIMS1 | P48059-2 | 0 | 292544.218 | 0 | 0 | 0 |
| LIN7C | Q9NUP9 | 0 | 0 | 0 | 0 | 0 |
| LINC01465 | Q8N7H1 | 0 | 0 | 0 | 0 | 0 |
| LINC02876 | F2Z3M2 | 0 | 0 | 0 | 0 | 0 |
| LIPE | Q05469-2 | 0 | 0 | 0 | 0 | 0 |
| LLGL1 | Q15334 | 0 | 109505.766 | 0 | 126941.54 | 0 |
| LMAN1 | P49257 | 0 | 34388.7 | 194025 | 189351.42 | 0 |
| LMAN2 | Q12907 | 0 | 384691.7 | 108413.43 | 565966.65 | 0 |
| LMAN2L | Q9H0V9-2 | 0 | 157922.75 | 43354.19 | 225382.346 | 0 |
| LMCD1 | Q9NZU5 | 223557.12 | 0 | 0 | 0 | 0 |
| LMCD1 | Q9NZU5-2 | 0 | 0 | 0 | 0 | 0 |
| LMF1 | Q96S06-2 | 0 | 0 | 0 | 0 | 0 |
| LMF2 | Q9BU23-2 | 0 | 0 | 16485.822 | 0 | 0 |
| LMNA | P02545 | 60623.637 | 223369.768 | 907262.99 | 621365.26 | 64421.613 |
| LMNA | P02545-2 | 60623.637 | 209210.7 | 813015.83 | 566581.65 | 64421.613 |
| LMNB1 | P20700 | 3827629.4 | 1910203.73 | 2352479.86 | 2498233.37 | 0 |
| LMNB2 | Q03252 | 923426.75 | 709344.01 | 1118636.03 | 1126581.83 | 0 |
| LMO4 | P61968 | 0 | 0 | 0 | 0 | 0 |
| LMO7 | Q8WWI1-2 | 0 | 0 | 0 | 0 | 0 |
| LMO7 | Q8WWI1 | 0 | 37426.133 | 0 | 0 | 0 |
| LMOD1 | P29536-2 | 0 | 0 | 0 | 0 | 0 |
| LMOD2 | Q6P5Q4 | 0 | 0 | 0 | 0 | 0 |
| LMOD3 | Q0VAK6 | 0 | 0 | 0 | 0 | 0 |
| LMX1B | O60663-2 | 0 | 0 | 0 | 0 | 0 |
| LNPEP | Q9UIQ6 | 0 | 0 | 0 | 102157.59 | 0 |
| LNPEP | Q9UIQ6-2 | 0 | 0 | 0 | 0 | 0 |
| LNPK | Q9C0E8-2 | 0 | 0 | 0 | 0 | 0 |
| LONP1 | P36776-2 | 0 | 336343.15 | 369271.005 | 316245.945 | 0 |
| LONRF1 | Q17RB8-2 | 0 | 0 | 0 | 0 | 0 |
| LOX | P28300 | 0 | 0 | 0 | 0 | 0 |
| LOXL1 | Q08397 | 0 | 0 | 63559.656 | 0 | 0 |
| LOXL2 | Q9Y4K0 | 0 | 0 | 0 | 0 | 0 |
| LOXL3 | P58215 | 0 | 0 | 0 | 0 | 0 |
| LOXL4 | Q96JB6 | 0 | 0 | 0 | 0 | 0 |
| LPCAT1 | Q8NF37 | 0 | 90552.89 | 25449.525 | 109332.086 | 0 |
| LPCAT2 | Q7L5N7-2 | 0 | 0 | 0 | 0 | 0 |
| LPCAT2 | Q7L5N7 | 0 | 0 | 0 | 0 | 0 |
| LPCAT3 | Q6P1A2-2 | 0 | 0 | 0 | 0 | 0 |
| LPCAT3 | Q6P1A2 | 0 | 0 | 43275.51 | 0 | 0 |

| Gene | ID | s1_11 | s1_12 | s1_13 | s1_14 | s1_15 |
|---|---|---|---|---|---|---|
| LPGAT1 | Q92604 | 0 | 0 | 0 | 0 | 0 |
| LPP | Q93052 | 39441.4 | 0 | 0 | 0 | 0 |
| LRBA | P50851-2 | 0 | 0 | 0 | 0 | 0 |
| LRG1 | P02750 | 0 | 0 | 0 | 0 | 0 |
| LRIG1 | Q96JA1-2 | 0 | 0 | 0 | 0 | 0 |
| LRP1 | Q07954 | 403705.9 | 418177.88 | 742498.95 | 779990.426 | 0 |
| LRPAP1 | P30533 | 0 | 0 | 0 | 0 | 0 |
| LRPPRC | P42704 | 0 | 230347.31 | 346659.4 | 252086.814 | 0 |
| LRRC17 | Q8N6Y2-2 | 0 | 0 | 0 | 0 | 0 |
| LRRC2 | Q9BYS8 | 0 | 0 | 0 | 0 | 0 |
| LRRC20 | Q8TCA0 | 0 | 0 | 0 | 0 | 0 |
| LRRC39 | Q96DD0-2 | 0 | 0 | 0 | 0 | 0 |
| LRRC40 | Q9H9A6 | 240200.7 | 305467.767 | 225595.025 | 227689.98 | 0 |
| LRRC41 | Q15345-3 | 0 | 0 | 0 | 0 | 0 |
| LRRC47 | Q8N1G4 | 534713.75 | 259652.632 | 548684.64 | 249539.32 | 0 |
| LRRC4B | Q9NT99 | 0 | 0 | 0 | 0 | 0 |
| LRRC57 | Q8N9N7 | 0 | 0 | 0 | 0 | 0 |
| LRRC59 | Q96AG4 | 706538.94 | 829055.573 | 1626652.567 | 520457.99 | 0 |
| LRRC75B | Q2VPJ9-2 | 0 | 0 | 0 | 0 | 0 |
| LRRC8D | Q7L1W4 | 0 | 0 | 0 | 0 | 0 |
| LRRFIP1 | Q32MZ4-2 | 0 | 73067.8 | 0 | 86677.086 | 0 |
| LRRFIP1 | Q32MZ4-4 | 0 | 73067.8 | 0 | 86677.086 | 0 |
| LRRFIP2 | Q9Y608-2 | 0 | 0 | 0 | 0 | 0 |
| LRRN1 | Q6UXK5 | 0 | 0 | 0 | 0 | 0 |
| LRRN4CL | Q8ND94 | 0 | 0 | 0 | 0 | 0 |
| LRSAM1 | Q6UWE0-3 | 0 | 81875.78 | 0 | 0 | 0 |
| LRWD1 | Q9UFC0 | 0 | 107303.59 | 0 | 0 | 0 |
| LSAMP | Q13449 | 0 | 64402.44 | 0 | 141837.33 | 0 |
| LSM1 | O15116 | 271643.62 | 123241.984 | 0 | 141774.4 | 0 |
| LSM12 | Q3MHD2-2 | 82662.2 | 291806.84 | 0 | 146746.39 | 0 |
| LSM14A | Q8ND56-2 | 329177.16 | 770672.94 | 529439.3 | 0 | 0 |
| LSM14B | Q9BX40 | 510192.26 | 334687.306 | 275710.748 | 280090.47 | 0 |
| LSM14B | Q9BX40-2 | 510192.26 | 334687.306 | 275710.748 | 280090.47 | 0 |
| LSM2 | Q9Y333 | 1812088.714 | 654460.566 | 1572555.806 | 882281.89 | 0 |
| LSM3 | P62310 | 429418.53 | 642948.734 | 566349.22 | 596956.4 | 0 |
| LSM4 | Q9Y4Z0 | 0 | 0 | 0 | 0 | 0 |
| LSM5 | Q9Y4Y9 | 1448366.2 | 2143418.844 | 1310630.4 | 2110256.2 | 0 |
| LSM6 | P62312 | 0 | 0 | 0 | 0 | 0 |
| LSM7 | Q9UK45 | 0 | 595167.677 | 91965.484 | 351343.1 | 0 |
| LSM8 | O95777 | 733756.205 | 755345.36 | 503750.72 | 799409.38 | 0 |
| LSP1 | P33241-2 | 0 | 0 | 0 | 0 | 0 |
| LSS | P48449-3 | 0 | 0 | 0 | 0 | 0 |
| LSS | P48449-2 | 0 | 0 | 0 | 0 | 0 |

| Gene | ID | s1_11 | s1_12 | s1_13 | s1_14 | s1_15 |
|---|---|---|---|---|---|---|
| LTA4H | P09960 | 347698.5 | 297425.12 | 795811 | 518858.97 | 0 |
| LTA4H | P09960-2 | 0 | 49837.96 | 54513.484 | 0 | 0 |
| LTBP1 | Q14766-2 | 0 | 0 | 0 | 0 | 0 |
| LTBP1 | Q14766-4 | 0 | 45983.887 | 65105.125 | 0 | 0 |
| LTBP1 | Q14766 | 0 | 0 | 75281.11 | 57905.48 | 0 |
| LTBP2 | Q14767 | 0 | 0 | 0 | 0 | 0 |
| LTBP3 | Q9NS15-2 | 0 | 0 | 0 | 0 | 0 |
| LTBP4 | Q8N2S1-2 | 0 | 0 | 61974.703 | 0 | 0 |
| LTF | P02788 | 0 | 0 | 148106.1 | 0 | 0 |
| LTN1 | O94822-3 | 0 | 0 | 0 | 0 | 0 |
| LTV1 | Q96GA3 | 0 | 0 | 0 | 0 | 0 |
| LUC7L | Q9NQ29-2 | 61890.145 | 79257.5 | 0 | 88911.4 | 0 |
| LUC7L2 | Q9Y383 | 148519.33 | 319250.46 | 67664.758 | 158097.8 | 0 |
| LUC7L3 | O95232 | 71683.64 | 298848.13 | 18142.664 | 206445.98 | 0 |
| LUM | P51884 | 612216.894 | 572544.45 | 1377251.145 | 1514666.995 | 49861.504 |
| LUZP1 | Q86V48-2 | 0 | 0 | 0 | 0 | 0 |
| LXN | Q9BS40 | 0 | 0 | 0 | 0 | 0 |
| LYAR | Q9NX58 | 0 | 0 | 0 | 0 | 0 |
| LYPLA1 | O75608-2 | 0 | 146886.4 | 0 | 101912.18 | 0 |
| LYPLA2 | O95372 | 868861.94 | 138731.88 | 0 | 149493.2 | 0 |
| LYPLAL1 | Q5VWZ2-2 | 0 | 0 | 0 | 0 | 0 |
| LYRM7 | Q5U5X0 | 0 | 0 | 0 | 0 | 0 |
| LYVE1 | Q9Y5Y7 | 0 | 0 | 0 | 0 | 0 |
| LYZ | P61626 | 0 | 0 | 0 | 0 | 0 |
| LZIC | Q8WZA0-2 | 540198.1 | 396643.013 | 827694.58 | 366396.6 | 0 |
| LZTFL1 | Q9NQ48 | 333525.47 | 0 | 0 | 0 | 0 |
| LZTFL1 | Q9NQ48-2 | 0 | 0 | 0 | 0 | 0 |
| M6PR | P20645 | 0 | 0 | 0 | 0 | 0 |
| MAB21L2 | Q9Y586 | 0 | 0 | 0 | 0 | 0 |
| MACF1 | Q9UPN3 | 0 | 117944.82 | 35552.934 | 115090.88 | 0 |
| MACF1 | Q9UPN3-3 | 0 | 120270.33 | 0 | 119276.766 | 0 |
| MACROD1 | Q9BQ69 | 0 | 223045.94 | 0 | 132113.27 | 0 |
| MACROH2A1 | O75367-2 | 1446058.1 | 1783120.96 | 1642148.94 | 1637175.87 | 0 |
| MACROH2A2 | Q9P0M6 | 908426.2 | 1342395.21 | 885381.98 | 1192522.17 | 0 |
| MAD1L1 | Q9Y6D9 | 0 | 0 | 0 | 0 | 0 |
| MAD1L1 | Q9Y6D9-3 | 36504.457 | 0 | 0 | 0 | 0 |
| MAD2L1 | Q13257 | 0 | 0 | 0 | 0 | 0 |
| MAF1 | Q9H063 | 0 | 0 | 0 | 0 | 0 |
| MAGED1 | Q9Y5V3-2 | 0 | 0 | 0 | 0 | 0 |
| MAGED2 | Q9UNF1 | 0 | 102382.91 | 309124.75 | 150172.23 | 0 |
| MAGED2 | Q9UNF1-2 | 0 | 38196.297 | 0 | 0 | 0 |
| MAGI2 | Q86UL8-2 | 0 | 0 | 0 | 0 | 0 |
| MAGOH | P61326-2 | 0 | 0 | 0 | 0 | 0 |

| Gene | ID | s1_11 | s1_12 | s1_13 | s1_14 | s1_15 |
| --- | --- | --- | --- | --- | --- | --- |
| MAGOH | P61326 | 0 | 0 | 0 | 0 | 0 |
| MAGOHB | Q96A72 | 669002.44 | 287231.28 | 560674.94 | 376412.44 | 0 |
| MAGT1 | Q9H0U3 | 0 | 0 | 0 | 0 | 0 |
| MAIP1 | Q8WWC4 | 0 | 0 | 0 | 0 | 0 |
| MAK16 | Q9BXY0 | 0 | 0 | 0 | 0 | 0 |
| MAN1A1 | P33908 | 0 | 0 | 0 | 0 | 0 |
| MAN1A2 | O60476 | 0 | 0 | 0 | 0 | 0 |
| MAN1B1 | Q9UKM7 | 0 | 0 | 0 | 0 | 0 |
| MAN2A1 | Q16706 | 0 | 0 | 0 | 0 | 0 |
| MAN2B1 | O00754-2 | 0 | 98191.76 | 133187.39 | 102883.555 | 0 |
| MAN2C1 | Q9NTJ4-2 | 0 | 0 | 0 | 0 | 0 |
| MANF | P55145 | 192514.67 | 0 | 196079.13 | 170654.015 | 0 |
| MAOA | P21397 | 0 | 0 | 0 | 0 | 0 |
| MAOB | P27338 | 37233.457 | 0 | 0 | 0 | 0 |
| MAP1A | P78559 | 0 | 151450.31 | 0 | 0 | 0 |
| MAP1B | P46821 | 577168.875 | 788588.02 | 991881.992 | 945343.505 | 0 |
| MAP1LC3A | Q9H492-2 | 0 | 0 | 0 | 0 | 0 |
| MAP1LC3B2 | A6NCE7 | 0 | 0 | 0 | 0 | 0 |
| MAP1S | Q66K74-2 | 0 | 325225.87 | 314318.93 | 249161.98 | 0 |
| MAP2 | P11137-3 | 0 | 162143.58 | 0 | 132632.19 | 0 |
| MAP2K1 | Q02750 | 428922.03 | 1136729 | 0 | 891362.44 | 0 |
| MAP2K1 | Q02750-2 | 0 | 34928.082 | 37007.95 | 0 | 0 |
| MAP2K2 | P36507 | 0 | 227317.81 | 0 | 146840.38 | 0 |
| MAP2K3 | P46734-2 | 0 | 0 | 0 | 0 | 0 |
| MAP2K4 | P45985 | 0 | 124909.17 | 0 | 179591.16 | 0 |
| MAP2K6 | P52564 | 0 | 237198.61 | 201570.88 | 107303.086 | 0 |
| MAP2K6 | P52564-2 | 0 | 0 | 0 | 0 | 0 |
| MAP3K20 | Q9NYL2-2 | 0 | 0 | 0 | 0 | 0 |
| MAP3K5 | Q99683-2 | 0 | 0 | 0 | 0 | 0 |
| MAP3K7 | O43318-2 | 0 | 0 | 0 | 0 | 0 |
| MAP4 | P27816 | 321836.941 | 540118.32 | 586142.004 | 388251.75 | 0 |
| MAP4 | P27816-4 | 0 | 0 | 0 | 0 | 0 |
| MAP4 | P27816-5 | 156332.56 | 499520.7 | 131646.9 | 177001.64 | 0 |
| MAP4 | P27816-6 | 0 | 0 | 0 | 22607.742 | 0 |
| MAP4K4 | O95819-6 | 0 | 0 | 0 | 0 | 0 |
| MAP4K4 | O95819-3 | 0 | 54855.375 | 73107.99 | 62511.7 | 0 |
| MAP4K4 | O95819-4 | 0 | 0 | 0 | 0 | 0 |
| MAP4K5 | Q9Y4K4 | 0 | 0 | 0 | 0 | 0 |
| MAP7D1 | Q3KQU3 | 0 | 0 | 0 | 0 | 0 |
| MAP7D1 | Q3KQU3-2 | 0 | 49883.855 | 0 | 0 | 0 |
| MAPK1 | P28482 | 0 | 191924.39 | 0 | 192131.23 | 0 |
| MAPK1 | P28482-2 | 0 | 0 | 0 | 0 | 0 |
| MAPK12 | P53778-2 | 0 | 0 | 0 | 0 | 0 |

| Gene | ID | s1_11 | s1_12 | s1_13 | s1_14 | s1_15 |
|---|---|---|---|---|---|---|
| MAPK14 | Q16539 | 0 | 127214.516 | 0 | 115069.85 | 0 |
| MAPK1IP1L | Q8NDC0 | 0 | 0 | 0 | 0 | 0 |
| MAPK3 | P27361-3 | 0 | 182782.8 | 0 | 0 | 0 |
| MAPK3 | P27361-2 | 0 | 0 | 0 | 0 | 0 |
| MAPK7 | Q13164-2 | 0 | 0 | 0 | 0 | 0 |
| MAPK8 | P45983-2 | 0 | 0 | 0 | 0 | 0 |
| MAPK8IP3 | Q9UPT6 | 0 | 0 | 0 | 0 | 0 |
| MAPK9 | P45984-5 | 0 | 0 | 0 | 0 | 0 |
| MAPKAP1 | Q9BPZ7-2 | 0 | 0 | 0 | 0 | 0 |
| MAPKAPK2 | P49137-2 | 0 | 0 | 0 | 0 | 0 |
| MAPKAPK3 | Q16644 | 0 | 0 | 0 | 0 | 0 |
| MAPRE1 | Q15691 | 553182.4 | 462521.57 | 982217.435 | 510600.68 | 0 |
| MAPRE2 | Q15555 | 370821.28 | 0 | 0 | 0 | 0 |
| MAPRE2 | Q15555-3 | 0 | 0 | 0 | 0 | 0 |
| MAPRE3 | Q9UPY8 | 0 | 0 | 0 | 0 | 0 |
| MAPT | P10636 | 0 | 0 | 0 | 0 | 0 |
| MARCHF5 | Q9NX47 | 0 | 0 | 30523.408 | 0 | 0 |
| MARCKS | P29966 | 881824.5 | 234739.1 | 831030.365 | 168390.94 | 0 |
| MARCKSL1 | P49006 | 450291.11 | 112042.357 | 0 | 81134.01 | 0 |
| MARK2 | Q7KZI7-13 | 0 | 0 | 0 | 0 | 0 |
| MARK3 | P27448-2 | 0 | 0 | 0 | 0 | 0 |
| MARS1 | P56192 | 204236.03 | 226968.39 | 291990.947 | 167944.765 | 0 |
| MAT2A | P31153 | 0 | 247328.89 | 301870.88 | 213803.16 | 0 |
| MAT2A | P31153-2 | 0 | 0 | 0 | 0 | 0 |
| MAT2B | Q9NZL9 | 0 | 102771.44 | 0 | 0 | 0 |
| MAT2B | Q9NZL9-2 | 0 | 0 | 0 | 0 | 0 |
| MATN1 | P21941 | 0 | 446606.21 | 5477667.44 | 1770344.16 | 0 |
| MATN2 | O00339-3 | 0 | 0 | 0 | 0 | 0 |
| MATN3 | O15232 | 0 | 90429.701 | 1017885.132 | 286806.36 | 0 |
| MATN4 | O95460-2 | 0 | 589547.97 | 1778644.475 | 1313938.364 | 0 |
| MATR3 | P43243 | 1923144.5 | 1538606.7 | 2693015.33 | 2352313.4 | 0 |
| MAU2 | Q9Y6X3 | 0 | 0 | 0 | 0 | 0 |
| MAVS | Q7Z434-4 | 0 | 0 | 0 | 0 | 0 |
| MAVS | Q7Z434 | 0 | 0 | 0 | 0 | 0 |
| MAX | P61244-2 | 0 | 0 | 0 | 0 | 0 |
| MAZ | P56270-2 | 0 | 0 | 0 | 0 | 0 |
| MB | P02144 | 1398808.127 | 404361.434 | 1260028.6 | 211468.06 | 2375463.966 |
| MB | P68082 | 0 | 0 | 0 | 0 | 0 |
| MBD1 | Q9UIS9-10 | 0 | 0 | 0 | 0 | 0 |
| MBD3 | O95983-2 | 0 | 235487.87 | 0 | 183538.52 | 0 |
| MBLAC2 | Q68D91-2 | 0 | 0 | 0 | 0 | 0 |
| MBNL1 | Q9NR56 | 0 | 21015.484 | 38030.906 | 62932.11 | 0 |
| MBNL1 | Q9NR56-2 | 0 | 0 | 33956.816 | 0 | 0 |

| Gene | ID | s1_11 | s1_12 | s1_13 | s1_14 | s1_15 |
|---|---|---|---|---|---|---|
| MBNL2 | Q5VZF2-2 | 0 | 0 | 0 | 0 | 0 |
| MBOAT7 | Q96N66-3 | 0 | 0 | 0 | 0 | 0 |
| MBTD1 | Q05BQ5-3 | 0 | 0 | 0 | 0 | 0 |
| MCAM | P43121 | 0 | 174250.34 | 0 | 293747.94 | 0 |
| MCAT | Q8IVS2 | 0 | 0 | 0 | 0 | 0 |
| MCCC1 | Q96RQ3 | 0 | 148018.535 | 61154.98 | 97162.43 | 0 |
| MCCC2 | Q9HCC0-2 | 0 | 151442.388 | 37545.555 | 115604.97 | 0 |
| MCEE | Q96PE7 | 0 | 0 | 0 | 0 | 0 |
| MCFD2 | Q8NI22-2 | 0 | 0 | 0 | 0 | 0 |
| MCM2 | P49736 | 742909.32 | 938454.402 | 1152769.65 | 1070067.53 | 0 |
| MCM3 | P25205-2 | 809344 | 1110922.04 | 1282874.81 | 994279.358 | 0 |
| MCM3AP | O60318-2 | 0 | 0 | 0 | 0 | 0 |
| MCM4 | P33991 | 853336.36 | 953089.029 | 635239.565 | 726512.105 | 0 |
| MCM5 | P33992 | 854779.02 | 572215.38 | 1238740.025 | 532387.99 | 0 |
| MCM6 | Q14566 | 471117.98 | 367590.738 | 581508.253 | 368968.4 | 0 |
| MCM7 | P33993 | 709170.43 | 673336.68 | 926477.307 | 768053.73 | 0 |
| MCMBP | Q9BTE3-2 | 0 | 90326.47 | 0 | 0 | 0 |
| MCRIP1 | C9JLW8 | 0 | 0 | 0 | 0 | 0 |
| MCTS1 | Q9ULC4-3 | 0 | 167327.42 | 0 | 109967.44 | 0 |
| MCTS1 | Q9ULC4-2 | 0 | 0 | 0 | 0 | 0 |
| MCU | Q8NE86-3 | 0 | 0 | 17827.67 | 0 | 0 |
| MDC1 | Q14676-2 | 66610.45 | 146709.385 | 122079.344 | 87728.7 | 0 |
| MDH1 | P40925-3 | 725709.5 | 852801.426 | 1375735.35 | 910680.5 | 0 |
| MDH1B | Q5I0G3-2 | 0 | 0 | 0 | 0 | 0 |
| MDH2 | P40926 | 6684143.65 | 2606793 | 6567145.788 | 3301574.37 | 0 |
| MDK | P21741 | 0 | 0 | 0 | 0 | 0 |
| MDN1 | Q9NU22 | 0 | 0 | 0 | 0 | 0 |
| MDP1 | Q86V88 | 0 | 0 | 0 | 0 | 0 |
| ME1 | P48163 | 0 | 0 | 0 | 0 | 0 |
| ME1 | P48163-2 | 0 | 0 | 0 | 0 | 0 |
| ME2 | P23368 | 0 | 253427.78 | 299124.88 | 259108.3 | 0 |
| ME2 | P23368-2 | 0 | 0 | 0 | 0 | 0 |
| ME3 | Q16798 | 0 | 0 | 0 | 0 | 0 |
| MEAF6 | Q9HAF1-2 | 411614.53 | 219773.6 | 44813.42 | 209565.6 | 0 |
| MEAK7 | Q6P9B6 | 0 | 148306 | 240779.76 | 214928.301 | 0 |
| MECOM | Q03112-3 | 63531.79 | 115405.752 | 0 | 87948.93 | 0 |
| MECOM | Q03112-1 | 0 | 0 | 0 | 0 | 0 |
| MECP2 | P51608-2 | 0 | 35330.445 | 0 | 0 | 0 |
| MECR | Q9BV79-2 | 0 | 0 | 0 | 0 | 0 |
| MED1 | Q15648 | 0 | 0 | 0 | 0 | 0 |
| MED10 | Q9BTT4 | 0 | 0 | 0 | 0 | 0 |
| MED11 | Q9P086 | 0 | 0 | 0 | 0 | 0 |
| MED14 | O60244 | 0 | 0 | 0 | 0 | 0 |

| Gene | ID | s1_11 | s1_12 | s1_13 | s1_14 | s1_15 |
|---|---|---|---|---|---|---|
| MED16 | Q9Y2X0-2 | 0 | 0 | 0 | 0 | 0 |
| MED17 | Q9NVC6 | 0 | 0 | 0 | 0 | 0 |
| MED19 | A0JLT2-2 | 0 | 0 | 0 | 0 | 0 |
| MED20 | Q9H944-2 | 0 | 0 | 0 | 0 | 0 |
| MED22 | Q15528-2 | 0 | 0 | 0 | 0 | 0 |
| MED23 | Q9ULK4-3 | 0 | 0 | 43375.758 | 0 | 0 |
| MED24 | O75448-2 | 0 | 0 | 0 | 0 | 0 |
| MED28 | Q9H204 | 0 | 0 | 0 | 0 | 0 |
| MED4 | Q9NPJ6 | 52965.793 | 182491.057 | 41847.566 | 229611.97 | 0 |
| MED4 | Q9NPJ6-2 | 0 | 0 | 0 | 0 | 0 |
| MED8 | Q96G25-2 | 0 | 0 | 0 | 0 | 0 |
| MEF2A | Q02078-2 | 0 | 0 | 0 | 0 | 0 |
| MEGF6 | O75095-2 | 0 | 0 | 0 | 0 | 0 |
| MEIS1 | O00470 | 0 | 0 | 0 | 0 | 0 |
| MELTF | P08582 | 0 | 0 | 0 | 0 | 0 |
| MEMO1 | Q9Y316-2 | 0 | 67700.9 | 0 | 0 | 0 |
| MEOX2 | P50222 | 0 | 0 | 0 | 0 | 0 |
| MEPCE | Q7L2J0 | 0 | 0 | 0 | 0 | 0 |
| MESD | Q14696 | 0 | 89896.82 | 0 | 119027.6 | 0 |
| MEST | Q5EB52-2 | 0 | 1317626 | 199173.87 | 1517506.71 | 0 |
| METAP1 | P53582 | 221952.56 | 127663.13 | 0 | 118855.15 | 0 |
| METAP2 | P50579 | 239985.61 | 211653.64 | 399910.47 | 245013.89 | 0 |
| METAP2 | P50579-2 | 0 | 41483.84 | 38927.664 | 27418.246 | 0 |
| METTL1 | Q9UBP6 | 0 | 0 | 0 | 0 | 0 |
| METTL1 | Q9UBP6-2 | 0 | 0 | 0 | 0 | 0 |
| METTL14 | Q9HCE5 | 34236.766 | 0 | 0 | 0 | 0 |
| METTL15 | A6NJ78-2 | 0 | 0 | 0 | 0 | 0 |
| METTL16 | Q86W50 | 0 | 0 | 0 | 0 | 0 |
| METTL16 | Q86W50-2 | 0 | 0 | 0 | 0 | 0 |
| METTL26 | Q96S19 | 0 | 0 | 0 | 0 | 0 |
| METTL2B | Q6P1Q9-2 | 0 | 0 | 0 | 0 | 0 |
| METTL3 | Q86U44 | 0 | 0 | 0 | 0 | 0 |
| METTL7A | Q9H8H3 | 31547.633 | 0 | 0 | 0 | 0 |
| MEX3A | A1L020 | 59156.97 | 58120.55 | 71310.91 | 0 | 0 |
| MEX3B | Q6ZN04 | 0 | 0 | 0 | 0 | 0 |
| MEX3D | Q86XN8-2 | 0 | 0 | 0 | 0 | 0 |
| MFAP1 | P55081 | 0 | 0 | 0 | 0 | 0 |
| MFAP2 | P55001-2 | 0 | 73372.504 | 409344.93 | 63640.035 | 0 |
| MFAP4 | P55083-2 | 44088.742 | 0 | 45814.246 | 0 | 0 |
| MFAP5 | Q13361-2 | 0 | 0 | 0 | 0 | 0 |
| MFF | Q9GZY8-2 | 0 | 0 | 0 | 14868.189 | 0 |
| MFF | Q9GZY8 | 32934.1 | 41702.59 | 55070.7 | 0 | 0 |
| MFGE8 | Q08431-3 | 0 | 0 | 0 | 0 | 0 |

| Gene | ID | s1_11 | s1_12 | s1_13 | s1_14 | s1_15 |
|---|---|---|---|---|---|---|
| MFGE8 | Q08431 | 0 | 0 | 0 | 0 | 0 |
| MFN1 | Q8IWA4 | 0 | 0 | 0 | 0 | 0 |
| MFN2 | O95140-2 | 0 | 0 | 0 | 0 | 0 |
| MFN2 | O95140 | 0 | 0 | 86755.21 | 0 | 0 |
| MFSD10 | Q14728 | 0 | 0 | 0 | 0 | 0 |
| MGA | Q8IWI9-3 | 0 | 0 | 0 | 0 | 0 |
| MGAT1 | P26572 | 0 | 0 | 0 | 0 | 0 |
| MGAT2 | Q10469 | 0 | 0 | 0 | 0 | 0 |
| MGLL | Q99685 | 0 | 0 | 0 | 0 | 0 |
| MGMT | P16455 | 0 | 106341.07 | 0 | 157151.75 | 0 |
| MGP | P08493-2 | 0 | 0 | 0 | 0 | 0 |
| MGST1 | P10620-2 | 0 | 0 | 0 | 0 | 0 |
| MGST2 | Q99735 | 0 | 0 | 0 | 0 | 0 |
| MGST3 | O14880 | 49740.582 | 0 | 105256.85 | 46667.348 | 0 |
| MIA | Q16674 | 0 | 0 | 0 | 0 | 0 |
| MIA2 | Q96PC5-10 | 0 | 0 | 0 | 0 | 0 |
| MIA3 | Q5JRA6-2 | 0 | 0 | 0 | 0 | 0 |
| MIB2 | Q96AX9-11 | 0 | 0 | 0 | 0 | 0 |
| MICAL1 | Q8TDZ2-4 | 0 | 98299.19 | 0 | 0 | 0 |
| MICALL1 | Q8N3F8 | 0 | 0 | 0 | 0 | 0 |
| MICOS10 | Q5TGZ0 | 0 | 0 | 0 | 0 | 0 |
| MICOS13 | Q5XKP0 | 41682.906 | 67524.59 | 77570.336 | 43726.184 | 0 |
| MICU1 | Q9BPX6-2 | 0 | 0 | 0 | 0 | 0 |
| MICU2 | Q8IYU8 | 0 | 0 | 0 | 0 | 0 |
| MID1 | O15344-2 | 0 | 0 | 0 | 0 | 0 |
| MIDEAS | Q6PJG2 | 0 | 0 | 0 | 0 | 0 |
| MIEN1 | Q9BRT3 | 0 | 0 | 0 | 0 | 0 |
| MIER1 | Q8N108-12 | 0 | 0 | 0 | 0 | 0 |
| MIF | P14174 | 157387.05 | 516530.8 | 766481.39 | 331305.62 | 0 |
| MIGA1 | Q8NAN2-2 | 0 | 0 | 0 | 0 | 0 |
| MINPP1 | Q9UNW1 | 0 | 104245.95 | 0 | 88870.52 | 0 |
| MIOS | Q9NXC5-2 | 0 | 0 | 0 | 0 | 0 |
| MKI67 | P46013 | 0 | 0 | 0 | 0 | 0 |
| MLEC | Q14165 | 0 | 134084.66 | 202413.23 | 221277.016 | 0 |
| MLF1 | P58340 | 0 | 0 | 0 | 0 | 0 |
| MLF2 | Q15773 | 0 | 0 | 0 | 0 | 0 |
| MLH1 | P40692 | 0 | 0 | 0 | 0 | 0 |
| MLIP | Q5VWP3-2 | 0 | 0 | 0 | 0 | 0 |
| MLIP | Q5VWP3-3 | 0 | 0 | 0 | 0 | 0 |
| MLIP | Q5VWP3-4 | 0 | 0 | 0 | 0 | 0 |
| MLLT1 | Q03111 | 0 | 0 | 0 | 0 | 0 |
| MLLT11 | Q13015 | 0 | 118712.96 | 0 | 133255.75 | 0 |
| MLYCD | O95822-2 | 0 | 0 | 0 | 0 | 0 |

| Gene | ID | s1_11 | s1_12 | s1_13 | s1_14 | s1_15 |
| --- | --- | --- | --- | --- | --- | --- |
| MMAA | Q8IVH4 | 0 | 0 | 0 | 0 | 0 |
| MMAB | Q96EY8 | 0 | 0 | 0 | 0 | 0 |
| MME | P08473 | 0 | 97681.95 | 296255.197 | 234565.99 | 0 |
| MMP14 | P50281 | 0 | 0 | 0 | 0 | 0 |
| MMP2 | P08253-2 | 0 | 61953.406 | 0 | 196689.05 | 0 |
| MMP8 | P22894 | 0 | 0 | 0 | 0 | 0 |
| MMP9 | P14780 | 0 | 0 | 0 | 0 | 0 |
| MMRN1 | Q13201 | 0 | 0 | 0 | 0 | 0 |
| MMRN2 | Q9H8L6 | 0 | 0 | 0 | 0 | 0 |
| MMS19 | Q96T76-8 | 0 | 0 | 0 | 0 | 0 |
| MMTAG2 | Q9BU76-3 | 0 | 0 | 0 | 0 | 0 |
| MMUT | P22033 | 0 | 113810.445 | 0 | 80196.11 | 0 |
| MNAT1 | P51948 | 0 | 0 | 0 | 0 | 0 |
| MNDA | P41218 | 0 | 0 | 0 | 0 | 0 |
| MOB1B | Q7L9L4-2 | 0 | 0 | 0 | 0 | 0 |
| MOB3A | Q96BX8 | 0 | 0 | 0 | 0 | 0 |
| MOB4 | Q9Y3A3-2 | 0 | 0 | 0 | 0 | 0 |
| MOCS2 | O96007 | 0 | 0 | 0 | 0 | 0 |
| MOCS3 | O95396 | 0 | 73601.03 | 0 | 100962.29 | 0 |
| MOGS | Q13724-2 | 0 | 97259.21 | 444460.26 | 135414.39 | 0 |
| MON2 | Q7Z3U7-2 | 0 | 0 | 0 | 0 | 0 |
| MORC2 | Q9Y6X9-2 | 0 | 74026.2 | 0 | 77492.58 | 0 |
| MORC3 | Q14149 | 0 | 0 | 0 | 0 | 0 |
| MORF4L1 | Q9UBU8-2 | 0 | 102341.586 | 0 | 0 | 0 |
| MOSPD1 | Q9UJG1-2 | 0 | 0 | 0 | 0 | 0 |
| MOSPD2 | Q8NHP6-2 | 0 | 0 | 0 | 0 | 0 |
| MOV10 | Q9HCE1 | 51840.844 | 88562.65 | 156146.969 | 163869.995 | 0 |
| MOXD1 | Q6UVY6-2 | 0 | 0 | 0 | 0 | 0 |
| MPC1 | Q9Y5U8 | 0 | 0 | 0 | 0 | 0 |
| MPC2 | O95563 | 0 | 0 | 0 | 0 | 0 |
| MPDU1 | O75352-2 | 0 | 0 | 0 | 0 | 0 |
| MPDZ | O75970-2 | 0 | 0 | 0 | 0 | 0 |
| MPDZ | O75970-3 | 0 | 44053.566 | 0 | 0 | 0 |
| MPG | P29372-2 | 0 | 0 | 0 | 0 | 0 |
| MPHOSPH10 | O00566 | 45301.242 | 33878.977 | 0 | 0 | 0 |
| MPHOSPH8 | Q99549 | 0 | 0 | 0 | 0 | 0 |
| MPHOSPH8 | Q99549-2 | 0 | 0 | 0 | 0 | 0 |
| MPI | P34949 | 0 | 112063.74 | 0 | 107405.49 | 0 |
| MPI | P34949-2 | 0 | 0 | 0 | 0 | 0 |
| MPO | P05164-2 | 0 | 0 | 0 | 0 | 0 |
| MPP1 | Q00013-2 | 0 | 0 | 0 | 0 | 0 |
| MPP3 | Q13368 | 0 | 0 | 0 | 0 | 0 |
| MPP6 | Q9NZW5 | 0 | 0 | 0 | 0 | 0 |

| Gene | ID | s1_11 | s1_12 | s1_13 | s1_14 | s1_15 |
| --- | --- | --- | --- | --- | --- | --- |
| MPP7 | Q5T2T1 | 0 | 0 | 0 | 0 | 0 |
| MPPED2 | Q15777-2 | 0 | 156484.6 | 0 | 217800.61 | 0 |
| MPRIP | Q6WCQ1-2 | 0 | 97571.99 | 0 | 113039.75 | 0 |
| MPST | P25325-2 | 546495.7 | 987827.9 | 597349.283 | 900929.56 | 0 |
| MPZ | P25189-2 | 0 | 0 | 0 | 0 | 0 |
| MPZL1 | O95297-2 | 0 | 0 | 0 | 0 | 0 |
| MRC1 | P22897 | 0 | 0 | 0 | 0 | 0 |
| MRC2 | Q9UBG0 | 0 | 410399.6 | 443357.66 | 523259.94 | 0 |
| MRE11 | P49959-2 | 48467.1 | 182445.624 | 209931.06 | 153054.55 | 0 |
| MRFAP1 | Q9Y605 | 0 | 0 | 0 | 0 | 0 |
| MRGBP | Q9NV56 | 0 | 0 | 0 | 0 | 0 |
| MRI1 | Q9BV20 | 0 | 0 | 0 | 0 | 0 |
| MRPL1 | Q9BYD6 | 0 | 167640.1 | 0 | 0 | 0 |
| MRPL10 | Q7Z7H8-2 | 0 | 0 | 0 | 0 | 0 |
| MRPL11 | Q9Y3B7-2 | 0 | 0 | 0 | 0 | 0 |
| MRPL12 | P52815 | 324555.34 | 402932.236 | 65515.668 | 254239.31 | 0 |
| MRPL13 | Q9BYD1 | 0 | 0 | 0 | 0 | 0 |
| MRPL14 | Q6P1L8 | 0 | 0 | 0 | 0 | 0 |
| MRPL15 | Q9P015 | 0 | 47668.844 | 46400.26 | 0 | 0 |
| MRPL16 | Q9NX20 | 0 | 0 | 0 | 0 | 0 |
| MRPL17 | Q9NRX2 | 0 | 0 | 0 | 0 | 0 |
| MRPL19 | P49406 | 0 | 0 | 0 | 0 | 0 |
| MRPL2 | Q5T653 | 69325.664 | 0 | 0 | 0 | 0 |
| MRPL21 | Q7Z2W9 | 0 | 42849.676 | 47844.676 | 0 | 0 |
| MRPL22 | Q9NWU5-2 | 0 | 0 | 0 | 0 | 0 |
| MRPL23 | Q16540 | 59201.566 | 0 | 0 | 0 | 0 |
| MRPL24 | Q96A35 | 0 | 0 | 0 | 0 | 0 |
| MRPL3 | P09001 | 0 | 0 | 0 | 0 | 0 |
| MRPL37 | Q9BZE1 | 0 | 0 | 0 | 29976.943 | 0 |
| MRPL38 | Q96DV4-2 | 0 | 0 | 0 | 0 | 0 |
| MRPL39 | Q9NYK5-2 | 0 | 0 | 0 | 0 | 0 |
| MRPL4 | Q9BYD3 | 0 | 0 | 0 | 0 | 0 |
| MRPL40 | Q9NQ50 | 273166 | 0 | 0 | 0 | 0 |
| MRPL41 | Q8IXM3 | 0 | 0 | 0 | 0 | 0 |
| MRPL44 | Q9H9J2 | 0 | 39766.934 | 52722.15 | 42084.266 | 0 |
| MRPL45 | Q9BRJ2 | 0 | 0 | 0 | 0 | 0 |
| MRPL46 | Q9H2W6 | 0 | 0 | 0 | 0 | 0 |
| MRPL47 | Q9HD33-2 | 0 | 0 | 0 | 0 | 0 |
| MRPL48 | Q96GC5-3 | 0 | 0 | 0 | 0 | 0 |
| MRPL49 | Q13405 | 0 | 0 | 0 | 0 | 0 |
| MRPL50 | Q8N5N7 | 0 | 0 | 0 | 0 | 0 |
| MRPL51 | Q4U2R6 | 0 | 0 | 0 | 0 | 0 |
| MRPL53 | Q96EL3 | 0 | 0 | 0 | 0 | 0 |

| Gene | ID | s1_11 | s1_12 | s1_13 | s1_14 | s1_15 |
|---|---|---|---|---|---|---|
| MRPL57 | Q9BQC6 | 0 | 0 | 0 | 0 | 0 |
| MRPL9 | Q9BYD2 | 0 | 78640.09 | 0 | 84215.234 | 0 |
| MRPS10 | P82664 | 0 | 0 | 0 | 0 | 0 |
| MRPS11 | P82912-2 | 0 | 0 | 0 | 0 | 0 |
| MRPS17 | Q9Y2R5 | 0 | 0 | 0 | 0 | 0 |
| MRPS18A | Q9NVS2-2 | 0 | 0 | 0 | 0 | 0 |
| MRPS18B | Q9Y676 | 0 | 0 | 0 | 0 | 0 |
| MRPS21 | P82921 | 0 | 0 | 0 | 0 | 0 |
| MRPS22 | P82650 | 0 | 101361.52 | 0 | 0 | 0 |
| MRPS23 | Q9Y3D9 | 0 | 0 | 0 | 0 | 0 |
| MRPS25 | P82663-2 | 0 | 0 | 0 | 0 | 0 |
| MRPS25 | P82663 | 0 | 0 | 0 | 0 | 0 |
| MRPS26 | Q9BYN8 | 0 | 87821.5 | 0 | 87282.09 | 0 |
| MRPS27 | Q92552-2 | 0 | 98256.32 | 0 | 93564.61 | 0 |
| MRPS28 | Q9Y2Q9 | 0 | 109974.81 | 0 | 97700.03 | 0 |
| MRPS31 | Q92665 | 0 | 0 | 0 | 0 | 0 |
| MRPS34 | P82930 | 0 | 0 | 0 | 0 | 0 |
| MRPS35 | P82673 | 0 | 0 | 0 | 0 | 0 |
| MRPS36 | P82909 | 0 | 0 | 0 | 0 | 0 |
| MRPS9 | P82933 | 0 | 0 | 0 | 0 | 0 |
| MRRF | Q96E11-3 | 0 | 0 | 0 | 0 | 0 |
| MRTO4 | Q9UKD2 | 0 | 282126.62 | 0 | 164306.05 | 0 |
| MSANTD2 | Q6P1R3-3 | 0 | 0 | 0 | 0 | 0 |
| MSH2 | P43246 | 256412.89 | 498111.957 | 420474.932 | 409529.204 | 0 |
| MSH3 | P20585 | 0 | 0 | 0 | 0 | 0 |
| MSH6 | P52701 | 269004.857 | 259481.05 | 499770.514 | 131577.36 | 0 |
| MSH6 | P52701-3 | 0 | 0 | 0 | 0 | 0 |
| MSI1 | O43347 | 641445.56 | 192443.266 | 63593.883 | 89585.312 | 0 |
| MSI2 | Q96DH6-2 | 591581.595 | 166439.583 | 390367.24 | 258514.55 | 0 |
| MSL1 | Q68DK7 | 0 | 0 | 0 | 0 | 0 |
| MSLN | Q13421-4 | 0 | 0 | 0 | 0 | 0 |
| MSMO1 | Q15800-2 | 0 | 0 | 0 | 0 | 0 |
| MSN | P26038 | 1248849.02 | 1072475.032 | 930151.368 | 974252.758 | 0 |
| MSRA | Q9UJ68-2 | 0 | 0 | 0 | 0 | 0 |
| MSRB3 | Q8IXL7-2 | 0 | 0 | 0 | 0 | 0 |
| MTA1 | Q13330 | 81844.07 | 264600.97 | 381184.32 | 311976.21 | 0 |
| MTA1 | Q13330-3 | 0 | 34016.348 | 14677.904 | 0 | 0 |
| MTA2 | O94776 | 115648.91 | 77880 | 303081.12 | 279650.8 | 0 |
| MTA3 | Q9BTC8-2 | 0 | 273371 | 388847.78 | 285916.89 | 0 |
| MTAP | Q13126 | 1109609.2 | 321739.16 | 733269.9 | 463350.53 | 0 |
| MTAP | Q13126-2 | 0 | 0 | 0 | 75886.57 | 0 |
| MTARC2 | Q969Z3 | 0 | 0 | 0 | 0 | 0 |
| MT-ATP6 | P00846 | 0 | 0 | 0 | 0 | 0 |

| Gene | ID | s1_11 | s1_12 | s1_13 | s1_14 | s1_15 |
| --- | --- | --- | --- | --- | --- | --- |
| MT-ATP8 | P03928 | 0 | 0 | 0 | 0 | 0 |
| MTCH1 | Q9NZJ7-2 | 0 | 0 | 85815 | 62994.746 | 0 |
| MTCH2 | Q9Y6C9 | 46869.723 | 0 | 79082.19 | 54802.766 | 0 |
| MT-CO1 | P00395 | 109322.37 | 0 | 56911.31 | 34353.625 | 0 |
| MT-CO2 | P00403 | 204069.34 | 198000.94 | 451170.2 | 348344.59 | 0 |
| MT-CO3 | P00414 | 0 | 0 | 39290.14 | 0 | 0 |
| MT-CYB | P00156 | 0 | 0 | 46264 | 0 | 0 |
| MTDH | Q86UE4 | 0 | 187098.11 | 478183.805 | 0 | 0 |
| MTFR1L | Q9H019-3 | 0 | 31837.709 | 0 | 0 | 0 |
| MTG2 | Q9H4K7 | 0 | 0 | 0 | 0 | 0 |
| MTHFD1 | P11586 | 259273.92 | 743248.71 | 626628.943 | 836056.364 | 0 |
| MTHFD1L | Q6UB35 | 0 | 0 | 0 | 0 | 0 |
| MTHFR | P42898-2 | 0 | 0 | 0 | 0 | 0 |
| MTHFS | P49914-2 | 0 | 0 | 0 | 0 | 0 |
| MTHFSD | Q2M296-2 | 0 | 0 | 0 | 0 | 0 |
| MTM1 | Q13496 | 0 | 0 | 0 | 0 | 0 |
| MTMR1 | Q13613-2 | 0 | 0 | 0 | 0 | 0 |
| MTMR12 | Q9C0I1-2 | 0 | 0 | 0 | 0 | 0 |
| MTMR2 | Q13614 | 0 | 0 | 0 | 0 | 0 |
| MTMR6 | Q9Y217-2 | 0 | 0 | 0 | 0 | 0 |
| MT-ND1 | P03886 | 38838.36 | 0 | 70624.59 | 0 | 0 |
| MT-ND2 | P03891 | 0 | 0 | 40219.285 | 0 | 0 |
| MT-ND3 | P03897 | 0 | 0 | 0 | 0 | 0 |
| MT-ND4 | P03905 | 0 | 0 | 33242.13 | 0 | 0 |
| MT-ND5 | P03915 | 0 | 0 | 54970.184 | 0 | 0 |
| MT-ND6 | P03923 | 0 | 0 | 0 | 0 | 0 |
| MTOR | P42345 | 0 | 0 | 0 | 0 | 0 |
| MTPN | P58546 | 0 | 81417.34 | 0 | 77834.5 | 0 |
| MTR | Q99707-2 | 0 | 124027.56 | 122419.09 | 101035.836 | 0 |
| MTRES1 | Q9P0P8 | 0 | 0 | 0 | 0 | 0 |
| MTREX | P42285 | 0 | 278867.75 | 453224.098 | 263892.22 | 0 |
| MTSS2 | Q765P7 | 0 | 0 | 0 | 0 | 0 |
| MTURN | Q8N3F0 | 0 | 0 | 0 | 0 | 0 |
| MTX1 | Q13505-3 | 0 | 0 | 0 | 0 | 0 |
| MTX1 | Q13505 | 0 | 0 | 21359.121 | 0 | 0 |
| MTX2 | O75431 | 49308.81 | 145429.62 | 73748.625 | 156709.572 | 0 |
| MTX3 | Q5HYI7 | 0 | 0 | 0 | 0 | 0 |
| MUC5B | Q9HC84 | 0 | 0 | 0 | 0 | 0 |
| MUSTN1 | Q8IVN3 | 0 | 0 | 0 | 0 | 0 |
| MVB12A | Q96EY5-2 | 0 | 35791.01 | 46719.38 | 0 | 0 |
| MVB12B | Q9H7P6-2 | 0 | 0 | 0 | 0 | 0 |
| MVD | P53602 | 0 | 155830.73 | 0 | 122830.63 | 0 |
| MVK | Q03426 | 0 | 0 | 0 | 0 | 0 |

| Gene | ID | s1_11 | s1_12 | s1_13 | s1_14 | s1_15 |
| --- | --- | --- | --- | --- | --- | --- |
| MVP | Q14764 | 0 | 0 | 0 | 0 | 0 |
| MXRA5 | Q9NR99 | 0 | 186708.72 | 71899.46 | 232458.843 | 0 |
| MXRA7 | P84157-2 | 0 | 0 | 0 | 0 | 0 |
| MXRA7 | P84157-3 | 0 | 0 | 0 | 0 | 0 |
| MXRA8 | Q9BRK3-2 | 0 | 0 | 0 | 0 | 0 |
| MYADM | Q96S97 | 0 | 0 | 210693.2 | 0 | 0 |
| MYBBP1A | Q9BQG0-2 | 0 | 105798.984 | 0 | 121020.85 | 0 |
| MYBPC1 | Q00872-4 | 1123192.133 | 379655.153 | 1972249.514 | 446547.576 | 1567298.89 |
| MYBPC1 | Q00872-6 | 1060082.55 | 337623.91 | 1972151.987 | 444023.326 | 1556264.28 |
| MYBPC1 | Q00872-7 | 1123192.063 | 379667.633 | 1972249.514 | 446547.576 | 1567298.89 |
| MYBPC2 | Q14324 | 47615.496 | 0 | 709865.56 | 0 | 94011.65 |
| MYBPH | Q13203 | 0 | 124391.916 | 289016.627 | 112711.48 | 0 |
| MYCBP | Q99417 | 0 | 0 | 0 | 0 | 0 |
| MYCBP2 | O75592-2 | 0 | 0 | 0 | 0 | 0 |
| MYDGF | Q969H8 | 0 | 0 | 0 | 0 | 0 |
| MYEF2 | Q9P2K5-2 | 0 | 0 | 0 | 0 | 0 |
| MYEF2 | Q9P2K5 | 0 | 0 | 0 | 0 | 0 |
| MYG1 | Q9HB07 | 610274.56 | 533242.95 | 337936.97 | 462601.8 | 0 |
| MYH1 | P12882 | 3642608.04 | 1786672.06 | 4811336.79 | 2041873.76 | 3557274.4 |
| MYH10 | P35580-2 | 1973730.61 | 1875509.294 | 3906515.385 | 2544833.94 | 0 |
| MYH11 | P35749-2 | 1589469.393 | 1504935.733 | 3560460.29 | 2022628.37 | 0 |
| MYH11 | P35749-3 | 136269.55 | 120445.79 | 106409.51 | 150838.89 | 0 |
| MYH13 | Q9UKX3 | 3420511.1 | 2036990.44 | 4455802.92 | 2360964.26 | 2808407.62 |
| MYH14 | Q7Z406-2 | 1227214.252 | 590304.424 | 2591608.193 | 805906.026 | 0 |
| MYH15 | Q9Y2K3 | 0 | 0 | 0 | 0 | 0 |
| MYH2 | Q9UKX2 | 3731795.9 | 1818456.98 | 4604082.36 | 2063569.12 | 4124900.74 |
| MYH3 | P11055 | 2808251.4 | 2283752.85 | 7794207.75 | 3050437.78 | 2406284.6 |
| MYH4 | Q9Y623 | 3230811.06 | 1858554.66 | 4876824.7 | 2244975.81 | 3396776.82 |
| MYH6 | P13533 | 3380573.9 | 1371081.82 | 2802183.16 | 1320983.19 | 2486384.86 |
| MYH7 | P12883 | 3611601.75 | 1320287.29 | 2550346.05 | 1129505 | 2784125.74 |
| MYH7B | A7E2Y1 | 572460.355 | 463811.16 | 671472.4 | 147791.03 | 510299.56 |
| MYH7B | A7E2Y1-3 | 0 | 0 | 0 | 0 | 0 |
| MYH8 | P13535 | 3587557.36 | 1844271.31 | 4430634.06 | 2125688.71 | 3833662.7 |
| MYH9 | P35579 | 1893987.44 | 1918345.17 | 2583056.33 | 2311665.634 | 0 |
| MYL1 | P05976 | 1248821.04 | 911848.79 | 1734306.12 | 1096986.594 | 1832440.364 |
| MYL1 | P05976-2 | 1247559.26 | 741496.78 | 1968397.12 | 1004364.316 | 1816698.613 |
| MYL10 | Q9BUA6 | 0 | 0 | 0 | 0 | 0 |
| MYL12B | O14950 | 1827779.61 | 774194.816 | 1715527.695 | 1523757.17 | 0 |
| MYL2 | P10916 | 813594.11 | 38372.867 | 523052.16 | 0 | 1117475.61 |
| MYL3 | P08590 | 1230364.09 | 170275.175 | 74622.48 | 91869.38 | 323881.11 |
| MYL4 | P12829 | 0 | 269399.34 | 531409.61 | 321899.75 | 0 |
| MYL5 | Q02045 | 0 | 0 | 0 | 0 | 0 |
| MYL6 | P60660 | 4180704.69 | 989733.13 | 3431699.6 | 9723578.22 | 0 |

| Gene | ID | s1_11 | s1_12 | s1_13 | s1_14 | s1_15 |
|---|---|---|---|---|---|---|
| MYL6 | P60660-2 | 4179770.23 | 1046042.58 | 3482567.22 | 9806907.07 | 0 |
| MYL6B | P14649 | 572250.2 | 340364.091 | 461764.495 | 390734.49 | 0 |
| MYL9 | P24844 | 2175896.38 | 478466.58 | 1795292.16 | 1010025.12 | 0 |
| MYLK | Q15746-11 | 0 | 0 | 0 | 0 | 0 |
| MYLK2 | Q9H1R3 | 0 | 0 | 0 | 0 | 0 |
| MYLPF | Q96A32 | 932735.096 | 1237069.27 | 2133663.79 | 2086163.68 | 1259653.866 |
| MYO18A | Q92614-2 | 39009.938 | 100270.37 | 0 | 96631.59 | 0 |
| MYO18B | Q8IUG5 | 0 | 0 | 0 | 0 | 0 |
| MYO18B | Q8IUG5-2 | 0 | 0 | 0 | 0 | 0 |
| MYO1B | O43795-2 | 0 | 239436.194 | 378673.157 | 304553.033 | 0 |
| MYO1C | O00159 | 0 | 123483.343 | 371404.5 | 98560.125 | 0 |
| MYO1C | O00159-2 | 0 | 0 | 0 | 0 | 0 |
| MYO1D | O94832 | 0 | 0 | 0 | 0 | 0 |
| MYO1E | Q12965 | 0 | 0 | 0 | 72631.01 | 0 |
| MYO1G | B0I1T2-3 | 0 | 0 | 0 | 0 | 0 |
| MYO5C | Q9NQX4 | 0 | 0 | 0 | 0 | 0 |
| MYO6 | Q9UM54-1 | 0 | 117593.15 | 41225.21 | 84011.836 | 0 |
| MYO9B | Q13459-2 | 0 | 63389.97 | 0 | 70857.88 | 0 |
| MYOC | Q99972 | 0 | 0 | 0 | 0 | 0 |
| MYOF | Q9NZM1-3 | 0 | 0 | 0 | 104378.28 | 0 |
| MYOF | Q9NZM1-2 | 0 | 0 | 0 | 0 | 0 |
| MYOF | Q9NZM1-6 | 0 | 0 | 17003.51 | 0 | 0 |
| MYOM1 | P52179-2 | 214369.215 | 87136.875 | 83888.68 | 61222.87 | 297900.16 |
| MYOM1 | P52179 | 170878.08 | 85606.28 | 82415.14 | 60147.465 | 292658.03 |
| MYOM2 | P54296 | 351329.04 | 193557.296 | 693424.418 | 186645.723 | 373210.72 |
| MYOM3 | Q5VTT5 | 50640.324 | 0 | 0 | 0 | 144905.1 |
| MYOT | Q9UBF9 | 241633.354 | 148423.956 | 77451.89 | 0 | 297785.28 |
| MYOZ1 | Q9NP98 | 417482.81 | 158508.11 | 101850.908 | 130686.14 | 509028.493 |
| MYOZ2 | Q9NPC6 | 0 | 0 | 0 | 0 | 0 |
| MYOZ3 | Q8TDC0-2 | 0 | 0 | 0 | 0 | 0 |
| MYOZ3 | Q8TDC0 | 39867.414 | 0 | 0 | 0 | 0 |
| MYPN | Q86TC9 | 0 | 0 | 0 | 0 | 0 |
| MZT1 | Q08AG7 | 0 | 40347.867 | 47705.08 | 20448.451 | 0 |
| N4BP1 | O75113 | 0 | 0 | 0 | 0 | 0 |
| N4BP2 | Q86UW6-2 | 0 | 0 | 0 | 0 | 0 |
| NAA10 | P41227 | 0 | 0 | 0 | 0 | 0 |
| NAA10 | P41227-2 | 0 | 0 | 0 | 0 | 0 |
| NAA15 | Q9BXJ9 | 0 | 88292.13 | 0 | 82085.63 | 0 |
| NAA25 | Q14CX7 | 0 | 0 | 0 | 0 | 0 |
| NAA50 | Q9GZZ1 | 0 | 68721.16 | 0 | 0 | 0 |
| NAB2 | Q15742 | 0 | 0 | 0 | 0 | 0 |
| NABP2 | Q9BQ15 | 0 | 0 | 0 | 0 | 0 |
| NACA | E9PAV3 | 851693.69 | 254824.48 | 647101.43 | 462296.42 | 0 |

| Gene | ID | s1_11 | s1_12 | s1_13 | s1_14 | s1_15 |
|---|---|---|---|---|---|---|
| NACA2 | Q9H009 | 0 | 0 | 0 | 0 | 0 |
| NACC1 | Q96RE7 | 0 | 30328.064 | 0 | 0 | 0 |
| NADK2 | Q4G0N4 | 339719.3 | 132385.27 | 294414.3 | 0 | 0 |
| NADK2 | Q4G0N4-2 | 0 | 0 | 0 | 0 | 0 |
| NAE1 | Q13564-2 | 418448.66 | 407176.414 | 459718.022 | 280552 | 0 |
| NAF1 | Q96HR8-2 | 0 | 0 | 0 | 0 | 0 |
| NAGA | P17050 | 0 | 0 | 0 | 0 | 0 |
| NAGK | Q9UJ70 | 0 | 129055.984 | 267983.56 | 162395.11 | 0 |
| NAGK | Q9UJ70-2 | 0 | 0 | 0 | 0 | 0 |
| NAGLU | P54802 | 0 | 0 | 0 | 0 | 0 |
| NAMPT | P43490 | 182194.73 | 171003.43 | 202930.64 | 127667.195 | 0 |
| NANP | Q8TBE9 | 0 | 0 | 0 | 0 | 0 |
| NANS | Q9NR45 | 493722.53 | 237390.573 | 431205.066 | 252277.86 | 0 |
| NAP1L1 | P55209-2 | 4584462.23 | 1187839.604 | 2336077.88 | 1635698.22 | 0 |
| NAP1L4 | Q99733-2 | 722520.06 | 485703.25 | 514373.48 | 530958.118 | 0 |
| NAPA | P54920 | 295984.2 | 213282.056 | 394538.34 | 219507.92 | 0 |
| NAPG | Q99747-2 | 0 | 0 | 0 | 0 | 0 |
| NAPRT | Q6XQN6-2 | 0 | 0 | 0 | 105581.96 | 0 |
| NARS1 | O43776 | 0 | 332321.4 | 375243.53 | 318106.53 | 0 |
| NASP | P49321 | 4414324.6 | 1933304.86 | 1587793.765 | 1530194 | 0 |
| NASP | P49321-4 | 4323768.5 | 1530149.5 | 1422731.9 | 1225368.9 | 0 |
| NAT10 | Q9H0A0 | 0 | 115275.26 | 0 | 0 | 0 |
| NAT10 | Q9H0A0-2 | 0 | 0 | 0 | 0 | 0 |
| NAXD | Q8IW45 | 0 | 0 | 0 | 0 | 0 |
| NAXD | Q8IW45-2 | 0 | 0 | 0 | 0 | 0 |
| NAXE | Q8NCW5-2 | 359721.62 | 0 | 577988.7 | 0 | 0 |
| NBAS | A2RRP1-2 | 0 | 0 | 0 | 0 | 0 |
| NBAS | A2RRP1 | 0 | 0 | 18153.453 | 0 | 0 |
| NBN | O60934 | 0 | 0 | 0 | 0 | 0 |
| NBPF19 | A0A087WUL8 | 0 | 0 | 0 | 0 | 0 |
| NBPF9 | P0DPF3 | 0 | 0 | 0 | 0 | 0 |
| NCALD | P61601 | 0 | 0 | 116317.74 | 0 | 0 |
| NCAM1 | P13591-1 | 434196.72 | 644741.4 | 950487.527 | 685080.156 | 0 |
| NCAM2 | O15394 | 0 | 0 | 0 | 0 | 0 |
| NCAPD2 | Q15021 | 0 | 73375.22 | 0 | 0 | 0 |
| NCAPG | Q9BPX3 | 0 | 118919.04 | 21585.693 | 123178.561 | 0 |
| NCAPH | Q15003 | 170084.47 | 128980.45 | 0 | 0 | 0 |
| NCBP1 | Q09161 | 165487.97 | 140328.61 | 182394.92 | 141795.1 | 0 |
| NCBP2 | P52298 | 0 | 0 | 0 | 0 | 0 |
| NCBP3 | Q53F19 | 0 | 0 | 0 | 0 | 0 |
| NCBP3 | Q53F19-2 | 0 | 0 | 0 | 0 | 0 |
| NCCRP1 | Q6ZVX7 | 0 | 0 | 0 | 0 | 0 |
| NCDN | Q9UBB6-2 | 0 | 0 | 0 | 0 | 0 |

| Gene | ID | s1_11 | s1_12 | s1_13 | s1_14 | s1_15 |
|---|---|---|---|---|---|---|
| NCEH1 | Q6PIU2-2 | 0 | 0 | 0 | 0 | 0 |
| NCF1B | A6NI72 | 0 | 0 | 0 | 0 | 0 |
| NCK1 | P16333 | 0 | 0 | 0 | 0 | 0 |
| NCK2 | O43639 | 0 | 0 | 0 | 0 | 0 |
| NCKAP1 | Q9Y2A7-2 | 0 | 110958.73 | 38768.23 | 84491.01 | 0 |
| NCL | P19338 | 3707256.5 | 2947363.58 | 2833790.27 | 3243454.08 | 0 |
| NCLN | Q969V3-2 | 0 | 0 | 34330.746 | 11248.19 | 0 |
| NCOA5 | Q9HCD5 | 149749.95 | 118935.898 | 72577.21 | 209701.014 | 0 |
| NCOR1 | O75376-2 | 0 | 0 | 0 | 0 | 0 |
| NCOR2 | Q9Y618-4 | 0 | 0 | 0 | 0 | 0 |
| NCS1 | P62166 | 0 | 81358.11 | 0 | 80088.02 | 0 |
| NCSTN | Q92542-2 | 0 | 0 | 12440.095 | 112022.945 | 0 |
| NDC1 | Q9BTX1-2 | 0 | 0 | 19621.234 | 0 | 0 |
| NDE1 | Q9NXR1-1 | 0 | 0 | 0 | 0 | 0 |
| NDEL1 | Q9GZM8-2 | 0 | 0 | 0 | 0 | 0 |
| NDFIP1 | Q9BT67-2 | 0 | 0 | 0 | 0 | 0 |
| NDRG1 | Q92597 | 0 | 0 | 0 | 0 | 0 |
| NDRG2 | Q9UN36 | 0 | 301575.03 | 702378.4 | 334247.25 | 0 |
| NDRG2 | Q9UN36-3 | 38235.715 | 0 | 0 | 0 | 0 |
| NDRG3 | Q9UGV2 | 0 | 131316.88 | 0 | 0 | 0 |
| NDUFA1 | O15239 | 0 | 0 | 0 | 0 | 0 |
| NDUFA10 | O95299 | 332763.1 | 334682.126 | 220236.976 | 357891.16 | 0 |
| NDUFA10 | O95299-2 | 0 | 0 | 0 | 0 | 0 |
| NDUFA11 | Q86Y39-2 | 0 | 0 | 0 | 43439.625 | 0 |
| NDUFA11 | Q86Y39 | 0 | 63022.63 | 68354.01 | 97686.194 | 0 |
| NDUFA12 | Q9UI09 | 0 | 0 | 0 | 0 | 0 |
| NDUFA13 | Q9P0J0-2 | 0 | 15583.537 | 30795.133 | 35628.055 | 0 |
| NDUFA13 | Q9P0J0 | 89153.06 | 65015.836 | 39555.01 | 0 | 0 |
| NDUFA2 | O43678 | 50342.84 | 41774.414 | 45378.04 | 60641.89 | 0 |
| NDUFA3 | O95167 | 0 | 43107.992 | 0 | 0 | 0 |
| NDUFA4 | O00483 | 0 | 32446.371 | 119954.336 | 0 | 0 |
| NDUFA5 | Q16718 | 0 | 0 | 0 | 0 | 0 |
| NDUFA5 | Q16718-2 | 0 | 0 | 0 | 0 | 0 |
| NDUFA6 | P56556 | 0 | 0 | 0 | 0 | 0 |
| NDUFA7 | O95182 | 0 | 0 | 0 | 0 | 0 |
| NDUFA8 | P51970 | 0 | 153376.19 | 203695.947 | 210009.03 | 0 |
| NDUFA9 | Q16795 | 51457.566 | 82435.386 | 36361.473 | 103953.633 | 0 |
| NDUFAB1 | O14561 | 0 | 0 | 0 | 0 | 0 |
| NDUFAF1 | Q9Y375 | 0 | 0 | 0 | 0 | 0 |
| NDUFAF3 | Q9BU61 | 0 | 0 | 0 | 0 | 0 |
| NDUFAF4 | Q9P032 | 0 | 0 | 0 | 0 | 0 |
| NDUFAF5 | Q5TEU4 | 0 | 0 | 0 | 0 | 0 |
| NDUFAF6 | Q330K2-2 | 0 | 0 | 0 | 0 | 0 |

| Gene | ID | s1_11 | s1_12 | s1_13 | s1_14 | s1_15 |
| --- | --- | --- | --- | --- | --- | --- |
| NDUFB1 | O75438 | 0 | 0 | 53550.34 | 0 | 0 |
| NDUFB10 | O96000 | 63306.785 | 43461.426 | 83924.763 | 87698.445 | 0 |
| NDUFB11 | Q9NX14-2 | 0 | 0 | 52183.023 | 0 | 0 |
| NDUFB2 | O95178 | 0 | 0 | 0 | 0 | 0 |
| NDUFB3 | O43676 | 0 | 0 | 18323.209 | 0 | 0 |
| NDUFB4 | O95168-2 | 0 | 0 | 55728.293 | 0 | 0 |
| NDUFB5 | O43674 | 0 | 0 | 0 | 0 | 0 |
| NDUFB5 | O43674-2 | 47711.133 | 0 | 0 | 0 | 0 |
| NDUFB6 | O95139 | 0 | 0 | 0 | 0 | 0 |
| NDUFB7 | P17568 | 0 | 0 | 40193.875 | 0 | 0 |
| NDUFB8 | O95169 | 0 | 0 | 0 | 0 | 0 |
| NDUFB8 | O95169-3 | 0 | 0 | 53178.605 | 0 | 0 |
| NDUFB9 | Q9Y6M9 | 0 | 0 | 0 | 57884.35 | 0 |
| NDUFC2 | O95298 | 0 | 0 | 0 | 0 | 0 |
| NDUFS1 | P28331-2 | 627167.728 | 423085.51 | 501259.37 | 492400.395 | 173927.11 |
| NDUFS2 | O75306 | 49246.758 | 185391.896 | 119892.866 | 139727.34 | 91310.35 |
| NDUFS3 | O75489 | 299963.38 | 249975.088 | 116345.323 | 330671.156 | 0 |
| NDUFS4 | O43181 | 0 | 0 | 0 | 0 | 0 |
| NDUFS5 | O43920 | 0 | 0 | 20389.95 | 0 | 0 |
| NDUFS6 | O75380 | 38365.05 | 147333.06 | 46651.887 | 84918.18 | 0 |
| NDUFS7 | O75251 | 0 | 0 | 0 | 0 | 0 |
| NDUFS7 | O75251-2 | 0 | 0 | 0 | 0 | 0 |
| NDUFS8 | O00217 | 0 | 42587.203 | 73801.009 | 50019.918 | 0 |
| NDUFV1 | P49821-2 | 38516.934 | 294641.455 | 72781.06 | 266533.543 | 0 |
| NDUFV2 | P19404 | 247098.53 | 166235.458 | 160648.42 | 0 | 0 |
| NDUFV3 | P56181-2 | 0 | 0 | 0 | 0 | 0 |
| NDUFV3 | P56181 | 0 | 0 | 0 | 0 | 0 |
| NEB | P20929-2 | 892449.75 | 890890.53 | 332013.66 | 234336.897 | 858822.19 |
| NEB | P20929-3 | 892449.75 | 482935.53 | 332013.66 | 234336.897 | 858822.19 |
| NEBL | O76041 | 0 | 0 | 0 | 0 | 0 |
| NEBL | O76041-2 | 0 | 0 | 0 | 0 | 0 |
| NECAP1 | Q8NC96 | 0 | 139817.58 | 0 | 124076.69 | 0 |
| NECAP1 | Q8NC96-2 | 0 | 31591.734 | 42796.55 | 0 | 0 |
| NECAP2 | Q9NVZ3-2 | 0 | 131093.2 | 0 | 120317.95 | 0 |
| NECTIN1 | Q15223 | 0 | 0 | 0 | 0 | 0 |
| NECTIN2 | Q92692-2 | 0 | 0 | 0 | 86340.164 | 0 |
| NECTIN3 | Q9NQS3-2 | 0 | 0 | 0 | 0 | 0 |
| NEDD1 | Q8NHV4-2 | 0 | 121163.432 | 36475.5 | 0 | 0 |
| NEDD4 | P46934-4 | 0 | 28213.53 | 46330.703 | 0 | 0 |
| NEDD4L | Q96PU5-2 | 0 | 133319 | 0 | 122518.29 | 0 |
| NEDD8 | Q15843 | 0 | 69844.803 | 0 | 56969.43 | 0 |
| NEFH | P12036-2 | 45964.613 | 312726.826 | 299694.19 | 197175.57 | 0 |
| NEFL | P07196 | 61647.305 | 318410.56 | 699499.09 | 838365.96 | 0 |

| Gene | ID | s1_11 | s1_12 | s1_13 | s1_14 | s1_15 |
| --- | --- | --- | --- | --- | --- | --- |
| NEFM | P07197 | 120398.8 | 254532.23 | 970381.41 | 738030.68 | 0 |
| NEGR1 | Q7Z3B1 | 0 | 0 | 0 | 0 | 0 |
| NEK6 | Q9HC98 | 0 | 0 | 0 | 0 | 0 |
| NEK7 | Q8TDX7 | 0 | 0 | 0 | 0 | 0 |
| NEK9 | Q8TD19 | 0 | 67570.82 | 0 | 0 | 0 |
| NELFA | Q9H3P2 | 0 | 0 | 0 | 0 | 0 |
| NELFB | Q8WX92-2 | 0 | 92573.336 | 0 | 89906.7 | 0 |
| NELFCD | Q8IXH7-4 | 0 | 222341.28 | 0 | 197263.03 | 0 |
| NELFE | P18615-3 | 313270.9 | 186716.79 | 0 | 193249.38 | 0 |
| NEMF | O60524-3 | 0 | 0 | 0 | 0 | 0 |
| NENF | Q9UMX5 | 0 | 0 | 0 | 0 | 0 |
| NEO1 | Q92859-2 | 0 | 183548.39 | 0 | 0 | 0 |
| NES | P48681 | 1141446.39 | 591076.74 | 1769831.75 | 1064772.2 | 0 |
| NEXN | Q0ZGT2 | 0 | 0 | 0 | 0 | 0 |
| NEXN | Q0ZGT2-2 | 0 | 0 | 0 | 0 | 0 |
| NF1 | P21359-2 | 0 | 0 | 0 | 0 | 0 |
| NFATC1 | O95644-4 | 0 | 0 | 0 | 0 | 0 |
| NFATC4 | Q14934-2 | 0 | 37597.223 | 41635.26 | 0 | 0 |
| NFIA | Q12857-3 | 0 | 149256.804 | 55568.727 | 127342.25 | 0 |
| NFIB | O00712-4 | 0 | 137222.83 | 0 | 136557.17 | 0 |
| NFIB | O00712 | 0 | 45829.766 | 60860.78 | 49892.312 | 0 |
| NFIC | P08651-2 | 0 | 28924.283 | 53992.52 | 101794.26 | 0 |
| NFIX | Q14938-4 | 0 | 126434.55 | 0 | 153550.92 | 0 |
| NFIX | Q14938-6 | 0 | 0 | 65663.28 | 0 | 0 |
| NFKB1 | P19838-2 | 0 | 33282.78 | 0 | 89371.195 | 0 |
| NFKB2 | Q00653-4 | 0 | 0 | 0 | 0 | 0 |
| NFRKB | Q6P4R8-2 | 0 | 0 | 0 | 0 | 0 |
| NFS1 | Q9Y697-2 | 0 | 78008.39 | 0 | 0 | 0 |
| NFU1 | Q9UMS0-3 | 0 | 0 | 0 | 0 | 0 |
| NFXL1 | Q6ZNB6-2 | 0 | 0 | 0 | 0 | 0 |
| NFYA | P23511-2 | 1029257.7 | 363699.34 | 539192.5 | 373613.06 | 0 |
| NFYB | P25208 | 0 | 0 | 0 | 0 | 0 |
| NFYC | Q13952-2 | 0 | 0 | 0 | 0 | 0 |
| NGDN | Q8NEJ9-2 | 0 | 0 | 0 | 0 | 0 |
| NGFR | P08138 | 0 | 0 | 0 | 0 | 0 |
| NGFR | P08138-2 | 0 | 0 | 0 | 0 | 0 |
| NGLY1 | Q96IV0-2 | 0 | 0 | 0 | 80586.55 | 0 |
| NHEJ1 | Q9H9Q4-2 | 0 | 99552.18 | 0 | 0 | 0 |
| NHLRC1 | Q6VVB1 | 0 | 0 | 0 | 0 | 0 |
| NHLRC2 | Q8NBF2 | 0 | 115943.79 | 0 | 63743.7 | 0 |
| NHLRC3 | Q5JS37-2 | 0 | 0 | 0 | 0 | 0 |
| NHP2 | Q9NX24 | 0 | 177327.84 | 0 | 63784.543 | 0 |
| NHSL2 | Q5HYW2-2 | 0 | 0 | 0 | 0 | 0 |

| Gene | ID | s1_11 | s1_12 | s1_13 | s1_14 | s1_15 |
|---|---|---|---|---|---|---|
| NIBAN1 | Q9BZQ8 | 0 | 0 | 0 | 0 | 0 |
| NIBAN2 | Q96TA1-2 | 0 | 144890.83 | 296343.75 | 164652.2 | 0 |
| NID1 | P14543 | 109291.699 | 136369.58 | 101692.927 | 201108.695 | 0 |
| NID2 | Q14112-2 | 244358.08 | 288310.99 | 621523.025 | 376405.715 | 0 |
| NID2 | Q14112 | 118722.29 | 125871.336 | 197581.28 | 110377.914 | 0 |
| NIF3L1 | Q9GZT8-2 | 0 | 234713.31 | 0 | 183727.83 | 0 |
| NIFK | Q9BYG3 | 0 | 127683.54 | 0 | 130954.77 | 0 |
| NIP7 | Q9Y221 | 0 | 0 | 0 | 0 | 0 |
| NIPBL | Q6KC79-2 | 0 | 178506.67 | 0 | 214396.08 | 0 |
| NIPSNAP1 | Q9BPW8 | 88455.59 | 523347.38 | 0 | 489038.193 | 0 |
| NIPSNAP2 | O75323 | 0 | 0 | 0 | 0 | 0 |
| NIPSNAP3A | Q9UFN0 | 0 | 490630.54 | 47235.29 | 361265.1 | 0 |
| NIPSNAP3B | Q9BS92 | 0 | 0 | 0 | 0 | 0 |
| NISCH | Q9Y2I1-3 | 0 | 0 | 0 | 0 | 0 |
| NIT1 | Q86X76-3 | 0 | 0 | 0 | 0 | 0 |
| NIT2 | Q9NQR4 | 0 | 114405.125 | 273340.8 | 138566.22 | 0 |
| NKAPD1 | Q6ZUT1-2 | 0 | 0 | 0 | 0 | 0 |
| NKIRAS2 | Q9NYR9-2 | 0 | 0 | 0 | 0 | 0 |
| NKRF | O15226-2 | 0 | 0 | 0 | 0 | 0 |
| NLE1 | Q9NVX2 | 0 | 0 | 0 | 0 | 0 |
| NLN | Q9BYT8 | 302533.62 | 127994.805 | 0 | 128064.46 | 0 |
| NLRX1 | Q86UT6 | 0 | 0 | 0 | 0 | 0 |
| NMD3 | Q96D46 | 0 | 0 | 0 | 0 | 0 |
| NME1 | P15531-2 | 0 | 189974.04 | 127612.526 | 0 | 0 |
| NME2 | P22392-2 | 91074.48 | 243250.85 | 159567.125 | 142334.182 | 0 |
| NME4 | O00746-2 | 0 | 0 | 0 | 0 | 0 |
| NMNAT1 | Q9HAN9 | 0 | 111657.086 | 0 | 0 | 0 |
| NMT1 | P30419-2 | 0 | 178637.83 | 0 | 171020.14 | 0 |
| NMT2 | O60551 | 0 | 0 | 0 | 0 | 0 |
| NNMT | P40261 | 0 | 0 | 0 | 0 | 0 |
| NNT | Q13423 | 114926.85 | 195262.494 | 129867.75 | 184527 | 69113.84 |
| NOB1 | Q9ULX3 | 0 | 0 | 0 | 0 | 0 |
| NOC3L | Q8WTT2 | 0 | 0 | 0 | 0 | 0 |
| NOC4L | Q9BVI4 | 0 | 0 | 0 | 0 | 0 |
| NOL10 | Q9BSC4-2 | 0 | 0 | 0 | 0 | 0 |
| NOL11 | Q9H8H0 | 0 | 0 | 0 | 0 | 0 |
| NOL3 | O60936-3 | 0 | 0 | 0 | 0 | 0 |
| NOL3 | O60936-1 | 0 | 0 | 0 | 0 | 0 |
| NOL6 | Q9H6R4-4 | 0 | 87723.22 | 0 | 77438.09 | 0 |
| NOL8 | Q76FK4-4 | 0 | 0 | 0 | 0 | 0 |
| NOL9 | Q5SY16 | 0 | 152398.57 | 0 | 0 | 0 |
| NOLC1 | Q14978-2 | 0 | 138466.66 | 0 | 130148.81 | 0 |
| NOMO1 | Q15155 | 0 | 52043.8 | 59538.535 | 21358.29 | 0 |

| Gene | ID | s1_11 | s1_12 | s1_13 | s1_14 | s1_15 |
| --- | --- | --- | --- | --- | --- | --- |
| NOMO2 | Q5JPE7-2 | 0 | 191625.46 | 59538.535 | 161444.26 | 0 |
| NOMO3 | P69849 | 0 | 0 | 19450.27 | 37143.258 | 0 |
| NONO | Q15233 | 2863823 | 1422976.47 | 2530705.53 | 1598201.38 | 0 |
| NOP10 | Q9NPE3 | 0 | 36685.3 | 0 | 0 | 0 |
| NOP2 | P46087-2 | 0 | 0 | 0 | 0 | 0 |
| NOP53 | Q9NZM5 | 0 | 0 | 0 | 0 | 0 |
| NOP56 | O00567 | 0 | 413846.867 | 455458.86 | 385596.757 | 0 |
| NOP58 | Q9Y2X3 | 0 | 318945.56 | 494316.005 | 328433.96 | 0 |
| NOP9 | Q86U38 | 0 | 0 | 0 | 0 | 0 |
| NOS1 | P29475-5 | 0 | 0 | 0 | 0 | 0 |
| NOSIP | Q9Y314 | 0 | 0 | 0 | 0 | 0 |
| NOTCH2 | Q04721 | 0 | 0 | 0 | 0 | 0 |
| NOTCH3 | Q9UM47 | 0 | 0 | 0 | 0 | 0 |
| NPC1 | O15118-2 | 0 | 0 | 0 | 0 | 0 |
| NPC2 | P61916-2 | 0 | 93349.75 | 0 | 116012.67 | 0 |
| NPEPL1 | Q8NDH3-2 | 0 | 0 | 0 | 0 | 0 |
| NPEPPS | P55786 | 544000.1 | 345297.7 | 919898.074 | 337426.91 | 0 |
| NPL | Q9BXD5-2 | 0 | 0 | 0 | 0 | 0 |
| NPLOC4 | Q8TAT6-2 | 241419.78 | 260337.963 | 392259.214 | 237447.62 | 0 |
| NPM1 | P06748-2 | 9768792.8 | 6785487.17 | 4740668.46 | 5833675.01 | 72641.25 |
| NPM3 | O75607 | 473902.34 | 179308.794 | 43896.71 | 176074.4 | 0 |
| NPR2 | P20594-2 | 0 | 0 | 0 | 0 | 0 |
| NPR3 | P17342-2 | 0 | 0 | 0 | 0 | 0 |
| NPTN | Q9Y639-1 | 0 | 0 | 0 | 0 | 0 |
| NQO2 | P16083 | 776830.4 | 122597.04 | 0 | 0 | 0 |
| NR2F2 | P24468-2 | 162200.56 | 109173.98 | 0 | 152183.64 | 0 |
| NR3C1 | P04150-10 | 0 | 0 | 0 | 0 | 0 |
| NRAP | Q86VF7-2 | 0 | 0 | 0 | 0 | 0 |
| NRAS | P01111 | 0 | 218730.47 | 0 | 208456.56 | 0 |
| NRBP1 | Q9UHY1 | 269430.28 | 317168.484 | 651112.02 | 529883.09 | 0 |
| NRDC | O43847-2 | 0 | 104175.97 | 0 | 99539.99 | 0 |
| NRF1 | Q16656-2 | 0 | 0 | 0 | 0 | 0 |
| NRK | Q7Z2Y5 | 0 | 0 | 0 | 0 | 0 |
| NRM | Q8IXM6 | 0 | 0 | 38701.414 | 0 | 0 |
| NRP1 | O14786 | 0 | 0 | 0 | 91960.64 | 0 |
| NRP2 | O60462-2 | 0 | 0 | 0 | 0 | 0 |
| NRXN1 | P58400-1 | 0 | 0 | 0 | 0 | 0 |
| NSA2 | O95478 | 0 | 0 | 54038.21 | 0 | 0 |
| NSD2 | O96028 | 0 | 104071.008 | 0 | 0 | 0 |
| NSD3 | Q9BZ95-2 | 0 | 0 | 0 | 0 | 0 |
| NSDHL | Q15738 | 0 | 157146.27 | 0 | 105924.23 | 0 |
| NSF | P46459 | 0 | 121883.98 | 0 | 128267.5 | 0 |
| NSF | P46459-2 | 0 | 0 | 0 | 0 | 0 |

| Gene | ID | s1_11 | s1_12 | s1_13 | s1_14 | s1_15 |
| --- | --- | --- | --- | --- | --- | --- |
| NSFL1C | Q9UNZ2-5 | 692284.2 | 194640.3 | 710904.1 | 501165.187 | 0 |
| NSMCE1 | Q8WV22 | 0 | 0 | 0 | 0 | 0 |
| NSMCE2 | Q96MF7 | 0 | 0 | 0 | 0 | 0 |
| NSMCE4A | Q9NXX6 | 0 | 0 | 0 | 0 | 0 |
| NSMCE4A | Q9NXX6-2 | 0 | 0 | 0 | 0 | 0 |
| NSRP1 | Q9H0G5 | 0 | 0 | 0 | 0 | 0 |
| NSUN2 | Q08J23-2 | 216786.78 | 158933.526 | 374008.89 | 200508.013 | 0 |
| NSUN6 | Q8TEA1 | 0 | 0 | 0 | 0 | 0 |
| NT5C | Q8TCD5 | 0 | 114264.73 | 0 | 122133.02 | 0 |
| NT5C1A | Q9BXI3 | 0 | 0 | 0 | 0 | 0 |
| NT5C2 | P49902 | 0 | 171218.66 | 0 | 157849.48 | 0 |
| NT5C3A | Q9H0P0-1 | 0 | 0 | 0 | 0 | 0 |
| NT5C3B | Q969T7-2 | 0 | 0 | 0 | 0 | 0 |
| NT5DC1 | Q5TFE4 | 0 | 92761.266 | 0 | 0 | 0 |
| NT5DC2 | Q9H857-2 | 0 | 118974.36 | 0 | 0 | 0 |
| NT5DC3 | Q86UY8-2 | 0 | 0 | 0 | 0 | 0 |
| NT5E | P21589 | 0 | 0 | 49313.18 | 92557.19 | 0 |
| NTAN1 | Q96AB6 | 0 | 0 | 0 | 0 | 0 |
| NTHL1 | P78549-2 | 0 | 0 | 0 | 0 | 0 |
| NTM | Q9P121-2 | 0 | 88012.02 | 0 | 0 | 0 |
| NTMT1 | Q9BV86 | 0 | 108784.4 | 213213.86 | 0 | 0 |
| NTPCR | Q9BSD7 | 324724.97 | 370583.88 | 329094.78 | 271640.12 | 0 |
| NUAK1 | O60285 | 0 | 0 | 0 | 0 | 0 |
| NUB1 | Q9Y5A7-2 | 0 | 0 | 0 | 0 | 0 |
| NUBP1 | P53384-2 | 0 | 0 | 0 | 98315.73 | 0 |
| NUBP2 | Q9Y5Y2 | 0 | 225250.765 | 323346.945 | 192873.27 | 0 |
| NUBPL | Q8TB37 | 0 | 0 | 0 | 0 | 0 |
| NUCB1 | Q02818 | 689029.3 | 408364.44 | 892536.6 | 593622.7 | 0 |
| NUCB2 | P80303-2 | 0 | 0 | 0 | 176995.38 | 0 |
| NUCKS1 | Q9H1E3 | 0 | 0 | 189670.78 | 0 | 0 |
| NUDC | Q9Y266 | 0 | 0 | 0 | 0 | 0 |
| NUDCD1 | Q96RS6 | 0 | 123588.31 | 0 | 94156.51 | 0 |
| NUDCD1 | Q96RS6-2 | 0 | 0 | 0 | 0 | 0 |
| NUDCD2 | Q8WVJ2 | 0 | 0 | 0 | 0 | 0 |
| NUDCD3 | Q8IVD9 | 0 | 0 | 0 | 0 | 0 |
| NUDT1 | P36639-2 | 0 | 30778.21 | 0 | 0 | 0 |
| NUDT16 | Q96DE0 | 0 | 183712.3 | 0 | 184601.12 | 0 |
| NUDT16L1 | Q9BRJ7 | 0 | 0 | 0 | 0 | 0 |
| NUDT2 | P50583 | 0 | 133971.48 | 0 | 123107.13 | 0 |
| NUDT21 | O43809 | 316248.35 | 435586.823 | 512781.2 | 343721.283 | 0 |
| NUDT3 | O95989 | 0 | 0 | 0 | 52863.254 | 0 |
| NUDT4 | Q9NZJ9 | 0 | 0 | 0 | 0 | 0 |
| NUDT4B | A0A024RBG1 | 0 | 0 | 0 | 0 | 0 |

| Gene | ID | s1_11 | s1_12 | s1_13 | s1_14 | s1_15 |
|---|---|---|---|---|---|---|
| NUDT5 | Q9UKK9 | 1075879 | 480030.747 | 416054.014 | 409174.8 | 0 |
| NUDT9 | Q9BW91-2 | 0 | 0 | 0 | 0 | 0 |
| NUFIP2 | Q7Z417 | 0 | 0 | 0 | 0 | 0 |
| NUMA1 | Q14980 | 908065.01 | 719269.13 | 1160224.964 | 964608.085 | 0 |
| NUMA1 | Q14980-2 | 902977.17 | 720843.66 | 1142655.064 | 966249.485 | 0 |
| NUMBL | Q9Y6R0 | 0 | 0 | 0 | 0 | 0 |
| NUP107 | P57740-2 | 0 | 0 | 0 | 0 | 0 |
| NUP107 | P57740 | 0 | 0 | 30307.508 | 0 | 0 |
| NUP133 | Q8WUM0 | 0 | 102069.441 | 83287.279 | 157005.719 | 0 |
| NUP153 | P49790-3 | 0 | 75045.95 | 0 | 133362.27 | 0 |
| NUP153 | P49790 | 0 | 52364.234 | 51214.797 | 41256.832 | 0 |
| NUP153 | P49790-2 | 0 | 37912.117 | 23177.867 | 0 | 0 |
| NUP155 | O75694 | 0 | 143647.004 | 288360.647 | 167330.09 | 0 |
| NUP160 | Q12769 | 0 | 0 | 26664.34 | 22941.473 | 0 |
| NUP188 | Q5SRE5-2 | 0 | 0 | 15267.145 | 0 | 0 |
| NUP205 | Q92621 | 0 | 0 | 87211.49 | 67359.86 | 0 |
| NUP210 | Q8TEM1 | 0 | 0 | 0 | 0 | 0 |
| NUP214 | P35658-2 | 55895.98 | 59593.246 | 61938.027 | 178732.336 | 0 |
| NUP35 | Q8NFH5-2 | 103075.76 | 55661.406 | 56805.86 | 116518.37 | 0 |
| NUP35 | Q8NFH5 | 0 | 46838.15 | 0 | 31444.176 | 0 |
| NUP37 | Q8NFH4 | 0 | 44653.527 | 0 | 0 | 0 |
| NUP42 | O15504 | 58584.95 | 0 | 0 | 64523.848 | 0 |
| NUP43 | Q8NFH3 | 0 | 75624.25 | 0 | 0 | 0 |
| NUP50 | Q9UKX7-2 | 0 | 35056.09 | 0 | 0 | 0 |
| NUP54 | Q7Z3B4-2 | 0 | 0 | 0 | 0 | 0 |
| NUP54 | Q7Z3B4-3 | 74136.96 | 102137.985 | 91856.671 | 110014.81 | 0 |
| NUP58 | Q9BVL2-2 | 87998.86 | 53705.617 | 86853.094 | 94321.073 | 0 |
| NUP62 | P37198 | 303054.72 | 69129.24 | 94199.03 | 213691.343 | 0 |
| NUP85 | Q9BW27 | 0 | 58374.402 | 47257.68 | 95105.454 | 0 |
| NUP88 | Q99567 | 0 | 143306.022 | 56184.81 | 35594.195 | 0 |
| NUP93 | Q8N1F7 | 0 | 340957.275 | 152871.875 | 317298.18 | 0 |
| NUP98 | P52948-2 | 0 | 0 | 0 | 0 | 0 |
| NUP98 | P52948-5 | 56800.38 | 43756.996 | 74253.678 | 58177.84 | 0 |
| NUTF2 | P61970 | 1568205 | 558688.564 | 854253.464 | 877981.004 | 0 |
| NVL | O15381-2 | 0 | 0 | 0 | 0 | 0 |
| NXF1 | Q9UBU9 | 54145.184 | 304252.46 | 231061.523 | 237283.187 | 0 |
| NXN | Q6DKJ4 | 358813.5 | 241662.684 | 318959.53 | 211324.6 | 0 |
| NXT1 | Q9UKK6 | 0 | 0 | 0 | 0 | 0 |
| NYNRIN | Q9P2P1 | 0 | 0 | 0 | 0 | 0 |
| OAT | P04181 | 0 | 178903.83 | 188876.31 | 227775.83 | 0 |
| OAT | P04181-2 | 0 | 0 | 0 | 0 | 0 |
| OBSCN | Q5VST9-3 | 65295.18 | 0 | 0 | 0 | 80278.19 |
| OBSCN | Q5VST9-6 | 64619.13 | 0 | 0 | 0 | 82281.33 |

| Gene | ID | s1_11 | s1_12 | s1_13 | s1_14 | s1_15 |
|---|---|---|---|---|---|---|
| OBSCN | Q5VST9-2 | 64678.855 | 0 | 0 | 0 | 82281.33 |
| OBSL1 | O75147-1 | 0 | 0 | 0 | 0 | 0 |
| OBSL1 | O75147 | 0 | 40549.277 | 45890.824 | 0 | 0 |
| OCIAD1 | Q9NX40 | 0 | 50105.055 | 69510.055 | 66422.76 | 0 |
| OCIAD1 | Q9NX40-2 | 0 | 0 | 0 | 0 | 0 |
| OCIAD2 | Q56VL3 | 0 | 0 | 0 | 0 | 0 |
| ODF2 | Q5BJF6-2 | 0 | 0 | 0 | 0 | 0 |
| ODR4 | Q5SWX8-4 | 0 | 0 | 0 | 0 | 0 |
| OGA | O60502 | 0 | 160588.2 | 107747.734 | 172749.98 | 0 |
| OGA | O60502-4 | 0 | 0 | 0 | 0 | 0 |
| OGDH | Q02218 | 27699.664 | 230609.182 | 270259.34 | 201847.42 | 0 |
| OGFOD1 | Q8N543-2 | 0 | 114273.04 | 0 | 87654.89 | 0 |
| OGFOD3 | Q6PK18-2 | 0 | 0 | 0 | 0 | 0 |
| OGFR | Q9NZT2-2 | 0 | 0 | 0 | 0 | 0 |
| OGN | P20774 | 62052.723 | 232909.54 | 647583.953 | 623505.385 | 0 |
| OGT | O15294 | 0 | 139102.913 | 96469.002 | 0 | 0 |
| OLA1 | Q9NTK5 | 534150.7 | 397509.215 | 652920.134 | 460264.248 | 0 |
| OLA1 | Q9NTK5-3 | 0 | 0 | 0 | 0 | 0 |
| OLFM4 | Q6UX06 | 0 | 0 | 0 | 0 | 0 |
| OLFML1 | Q6UWY5 | 0 | 0 | 0 | 0 | 0 |
| OLFML3 | Q9NRN5-2 | 0 | 127578.384 | 46722.477 | 139937.928 | 0 |
| OMA1 | Q96E52 | 0 | 0 | 0 | 0 | 0 |
| OMD | Q99983 | 0 | 0 | 0 | 0 | 0 |
| OPA1 | O60313-10 | 0 | 43090.73 | 65966.336 | 90235.39 | 0 |
| OPLAH | O14841 | 0 | 0 | 0 | 0 | 0 |
| OPTN | Q96CV9-2 | 0 | 0 | 0 | 0 | 0 |
| OR52P1P | Q8NH57 | 0 | 0 | 0 | 0 | 0 |
| ORC2 | Q13416 | 0 | 0 | 0 | 0 | 0 |
| ORC4 | O43929-2 | 0 | 0 | 0 | 0 | 0 |
| ORM1 | P02763 | 0 | 0 | 0 | 0 | 0 |
| ORM2 | P19652 | 0 | 0 | 0 | 0 | 0 |
| ORMDL1 | Q9P0S3 | 0 | 0 | 0 | 0 | 0 |
| ORMDL2 | Q53FV1 | 0 | 0 | 0 | 0 | 0 |
| ORMDL3 | Q8N138-4 | 0 | 0 | 0 | 0 | 0 |
| OS9 | Q13438-2 | 0 | 0 | 39480.754 | 0 | 0 |
| OSBP | P22059 | 0 | 83036.64 | 0 | 100856.77 | 0 |
| OSBPL11 | Q9BXB4 | 0 | 0 | 0 | 0 | 0 |
| OSBPL1A | Q9BXW6 | 0 | 120118.13 | 0 | 118367.87 | 0 |
| OSBPL6 | Q9BZF3-2 | 0 | 0 | 0 | 0 | 0 |
| OSBPL8 | Q9BZF1-2 | 0 | 0 | 25955.979 | 0 | 0 |
| OSBPL9 | Q96SU4-2 | 0 | 0 | 0 | 0 | 0 |
| OSGEP | Q9NPF4 | 0 | 105594.13 | 0 | 0 | 0 |
| OSMR | Q99650 | 0 | 0 | 0 | 0 | 0 |

| Gene | ID | s1_11 | s1_12 | s1_13 | s1_14 | s1_15 |
|---|---|---|---|---|---|---|
| OSR1 | Q8TAX0 | 0 | 0 | 0 | 0 | 0 |
| OST4 | P0C6T2 | 0 | 0 | 0 | 0 | 0 |
| OSTC | Q9NRP0-2 | 0 | 0 | 0 | 0 | 0 |
| OSTF1 | Q92882 | 0 | 108924.695 | 0 | 146815.66 | 0 |
| OTOG | Q6ZRI0 | 0 | 0 | 0 | 0 | 0 |
| OTUB1 | Q96FW1 | 214573.16 | 234561.852 | 346287.91 | 314068.28 | 0 |
| OTUD4 | Q01804 | 0 | 0 | 0 | 0 | 0 |
| OTUD4 | Q01804-3 | 0 | 0 | 0 | 0 | 0 |
| OTUD6B | Q8N6M0-2 | 0 | 0 | 0 | 0 | 0 |
| OTUD7B | Q6GQQ9-2 | 0 | 0 | 0 | 0 | 0 |
| OTULIN | Q96BN8 | 0 | 0 | 0 | 0 | 0 |
| OXCT1 | P55809 | 259113.11 | 225905.5 | 223729.11 | 268264.28 | 0 |
| OXR1 | Q8N573-2 | 364486.34 | 0 | 0 | 0 | 0 |
| OXSM | Q9NWU1 | 0 | 0 | 0 | 0 | 0 |
| OXSR1 | O95747 | 349435.9 | 293368.317 | 473863.78 | 225044.16 | 0 |
| P3H1 | Q32P28 | 0 | 203171.03 | 436743.354 | 310109.1 | 0 |
| P3H1 | Q32P28-3 | 0 | 0 | 0 | 0 | 0 |
| P3H2 | Q8IVL5-2 | 0 | 0 | 0 | 0 | 0 |
| P3H3 | Q8IVL6 | 0 | 183806.615 | 273400.316 | 227551.628 | 0 |
| P3H4 | Q92791 | 0 | 0 | 0 | 0 | 0 |
| P4HA1 | P13674 | 0 | 369238.28 | 634079.134 | 470997.99 | 0 |
| P4HA1 | P13674-2 | 0 | 0 | 0 | 0 | 0 |
| P4HA2 | O15460-2 | 0 | 104621.6 | 0 | 157720.72 | 0 |
| P4HB | P07237 | 1340763.416 | 713510.572 | 1370173.002 | 1031043.617 | 0 |
| PA2G4 | Q9UQ80 | 1552387.195 | 615056.45 | 1010250.054 | 721989.32 | 0 |
| PABPC1 | P11940 | 1631810.88 | 816398.134 | 922212.34 | 770833.926 | 0 |
| PABPC4 | Q13310-2 | 1167703.75 | 508357.64 | 620911.75 | 508576.32 | 0 |
| PABPN1 | Q86U42-2 | 765756.78 | 613139.735 | 645326.077 | 609440.95 | 0 |
| PACS1 | Q6VY07-2 | 0 | 0 | 0 | 0 | 0 |
| PACS2 | Q86VP3-2 | 0 | 0 | 0 | 0 | 0 |
| PACSIN2 | Q9UNF0-2 | 0 | 81589.04 | 0 | 74157.72 | 0 |
| PACSIN3 | Q9UKS6 | 0 | 0 | 0 | 0 | 0 |
| PADI2 | Q9Y2J8 | 36191.22 | 0 | 0 | 0 | 0 |
| PADI4 | Q9UM07 | 0 | 0 | 0 | 0 | 0 |
| PAEP | P09466-2 | 0 | 115015.45 | 0 | 0 | 0 |
| PAF1 | Q8N7H5-3 | 101783.96 | 107880.26 | 0 | 112051.83 | 0 |
| PAFAH1B1 | P43034 | 383904.84 | 128589.832 | 317828.105 | 102934.336 | 0 |
| PAFAH1B2 | P68402 | 551618.44 | 518198.88 | 1341363.6 | 1303167.19 | 0 |
| PAFAH1B3 | Q15102 | 246782.75 | 259438.503 | 411528.888 | 260242.92 | 0 |
| PAICS | P22234 | 867754.3 | 541103.253 | 629658.766 | 510164.6 | 0 |
| PAICS | P22234-2 | 0 | 0 | 43880 | 30976.844 | 0 |
| PAIP1 | Q9H074-2 | 0 | 323278.78 | 0 | 141316.89 | 0 |
| PAIP1 | Q9H074 | 0 | 0 | 0 | 0 | 0 |

| Gene | ID | s1_11 | s1_12 | s1_13 | s1_14 | s1_15 |
| --- | --- | --- | --- | --- | --- | --- |
| PAK1 | Q13153-2 | 917146.44 | 223238.933 | 525011.057 | 264206.41 | 0 |
| PAK1IP1 | Q9NWT1 | 0 | 161124.31 | 0 | 159687.98 | 0 |
| PAK2 | Q13177 | 906127.11 | 386469.943 | 504252.763 | 361374.247 | 0 |
| PALD1 | Q9ULE6 | 0 | 0 | 0 | 0 | 0 |
| PALLD | Q8WX93-3 | 0 | 113756.16 | 0 | 153254.95 | 0 |
| PALLD | Q8WX93 | 46900.582 | 70240.84 | 76817.5 | 45233.082 | 0 |
| PALLD | Q8WX93-9 | 0 | 62201.02 | 71792 | 0 | 0 |
| PALM | O75781-2 | 0 | 0 | 0 | 0 | 0 |
| PALM2 | Q8IXS6-2 | 0 | 146541.197 | 0 | 122699.87 | 0 |
| PALMD | Q9NP74-2 | 0 | 0 | 0 | 0 | 0 |
| PAN2 | Q504Q3-2 | 0 | 0 | 0 | 0 | 0 |
| PANK2 | Q9BZ23-3 | 0 | 0 | 0 | 0 | 0 |
| PANK4 | Q9NVE7 | 0 | 74111.266 | 0 | 104337.47 | 0 |
| PANX1 | Q96RD7-2 | 0 | 0 | 0 | 0 | 0 |
| PANX3 | Q96QZ0 | 0 | 0 | 0 | 0 | 0 |
| PAPOLA | P51003 | 0 | 168004.11 | 0 | 111460.625 | 0 |
| PAPSS1 | O43252 | 603483.75 | 417868.827 | 753312.976 | 429400.234 | 0 |
| PAPSS2 | O95340-2 | 0 | 126439.555 | 499255.878 | 193071.31 | 0 |
| PARD3 | Q8TEW0-2 | 42206.438 | 116153.656 | 39853.95 | 0 | 0 |
| PARK7 | Q99497 | 4718488.86 | 2399673.995 | 2859179.35 | 2522997.32 | 0 |
| PARL | Q9H300-2 | 0 | 0 | 0 | 0 | 0 |
| PARN | O95453-2 | 0 | 0 | 0 | 0 | 0 |
| PARP1 | P09874 | 1022694.53 | 1029692.322 | 1173151.56 | 965899.442 | 0 |
| PARP2 | Q9UGN5-2 | 0 | 0 | 0 | 0 | 0 |
| PARS2 | Q7L3T8 | 0 | 0 | 0 | 0 | 0 |
| PARVA | Q9NVD7 | 0 | 0 | 232295.84 | 64699.54 | 0 |
| PATZ1 | Q9HBE1-2 | 0 | 60484.156 | 0 | 0 | 0 |
| PAXBP1 | Q9Y5B6-2 | 0 | 0 | 0 | 0 | 0 |
| PAXX | Q9BUH6 | 0 | 179547.6 | 0 | 0 | 0 |
| PBDC1 | Q9BVG4 | 237043.31 | 253720.035 | 287802.44 | 302398 | 0 |
| PBRM1 | Q86U86-2 | 82394.13 | 210855.454 | 0 | 139406.3 | 0 |
| PBX1 | P40424-2 | 0 | 0 | 0 | 0 | 0 |
| PBX2 | P40425 | 0 | 0 | 0 | 0 | 0 |
| PBXIP1 | Q96AQ6 | 0 | 0 | 0 | 0 | 0 |
| PC | P11498 | 0 | 125404.46 | 0 | 118440.48 | 0 |
| PCBD1 | P61457 | 0 | 0 | 0 | 0 | 0 |
| PCBD2 | Q9H0N5 | 0 | 0 | 0 | 0 | 0 |
| PCBP1 | Q15365 | 1563569.79 | 831731.095 | 1182043.08 | 858888.78 | 0 |
| PCBP2 | Q15366-2 | 952147.8 | 654304.49 | 1017246.71 | 754074.33 | 0 |
| PCBP2 | Q15366-3 | 1034010.87 | 656663.69 | 923617.64 | 752370.78 | 0 |
| PCBP3 | P57721-4 | 851482.802 | 427245.116 | 711598.85 | 476312.29 | 0 |
| PCBP3 | P57721-2 | 0 | 74390.55 | 123908.234 | 0 | 0 |
| PCBP4 | P57723 | 0 | 0 | 0 | 0 | 0 |

| Gene | ID | s1_11 | s1_12 | s1_13 | s1_14 | s1_15 |
|---|---|---|---|---|---|---|
| PCCA | P05165-2 | 0 | 81535.98 | 0 | 95470.13 | 0 |
| PCCB | P05166 | 0 | 126859.33 | 0 | 149482.61 | 0 |
| PCCB | P05166-2 | 0 | 0 | 0 | 0 | 0 |
| PCDH11X | Q9BZA7-6 | 0 | 0 | 0 | 0 | 0 |
| PCDH7 | O60245-2 | 0 | 0 | 0 | 0 | 0 |
| PCDHGA2 | Q9Y5H1 | 0 | 0 | 0 | 0 | 0 |
| PCDHGC3 | Q9UN70 | 0 | 0 | 0 | 0 | 0 |
| PCDHGC3 | Q9UN70-2 | 0 | 0 | 0 | 0 | 0 |
| PCF11 | O94913 | 0 | 0 | 0 | 0 | 0 |
| PCID2 | Q5JVF3-3 | 0 | 0 | 0 | 0 | 0 |
| PCID2 | Q5JVF3-2 | 0 | 0 | 0 | 0 | 0 |
| PCIF1 | Q9H4Z3 | 0 | 0 | 0 | 0 | 0 |
| PCK2 | Q16822-3 | 0 | 0 | 0 | 0 | 0 |
| PCM1 | Q15154-5 | 0 | 22200.049 | 0 | 0 | 0 |
| PCMT1 | P22061-2 | 775121.544 | 320107.905 | 844965.275 | 435606.464 | 0 |
| PCNA | P12004 | 1998850.666 | 1941529.7 | 1011571.162 | 1332892.074 | 0 |
| PCNP | Q8WW12 | 0 | 0 | 0 | 0 | 0 |
| PCNP | Q8WW12-2 | 0 | 0 | 0 | 0 | 0 |
| PCNT | O95613-2 | 0 | 0 | 0 | 0 | 0 |
| PCNX2 | A6NKB5 | 0 | 0 | 0 | 0 | 0 |
| PCNX3 | Q9H6A9 | 0 | 0 | 0 | 0 | 0 |
| PCOLCE | Q15113 | 0 | 145867.14 | 348865.33 | 182850.78 | 0 |
| PCYOX1 | Q9UHG3 | 223281.7 | 294495.3 | 580044.8 | 342798.03 | 0 |
| PCYOX1L | Q8NBM8 | 0 | 0 | 0 | 0 | 0 |
| PCYT1A | P49585 | 41587.195 | 135349.689 | 50399.453 | 177539.375 | 0 |
| PCYT2 | Q99447-3 | 0 | 63401.805 | 0 | 62861.656 | 0 |
| PDAP1 | Q13442 | 0 | 0 | 0 | 0 | 0 |
| PDCD10 | Q9BUL8 | 0 | 219508.38 | 0 | 228955.64 | 0 |
| PDCD11 | Q14690 | 0 | 147456.25 | 0 | 116799.56 | 0 |
| PDCD4 | Q53EL6-2 | 567013.3 | 387390 | 325175.38 | 435719.62 | 0 |
| PDCD5 | O14737 | 0 | 0 | 0 | 0 | 0 |
| PDCD6 | O75340 | 0 | 482424.03 | 133191.28 | 391105.9 | 0 |
| PDCD6 | O75340-2 | 0 | 58573.867 | 64443.883 | 0 | 0 |
| PDCD6IP | Q8WUM4-2 | 91553.95 | 432174.47 | 344112.194 | 294040.84 | 0 |
| PDCL3 | Q9H2J4 | 0 | 58587.156 | 0 | 0 | 0 |
| PDE12 | Q6L8Q7-2 | 0 | 206654.42 | 0 | 180647.5 | 0 |
| PDE6D | O43924 | 0 | 0 | 0 | 0 | 0 |
| PDF | Q9HBH1 | 0 | 0 | 0 | 0 | 0 |
| PDGFRA | P16234 | 0 | 0 | 0 | 0 | 0 |
| PDGFRB | P09619 | 0 | 111320.4 | 19288.637 | 153805.656 | 0 |
| PDHA1 | P08559-4 | 553086.1 | 432269.364 | 663292.143 | 317704.273 | 0 |
| PDHA1 | P08559-2 | 0 | 0 | 0 | 0 | 0 |
| PDHB | P11177-2 | 957463.4 | 233514.58 | 958154.75 | 352839.52 | 0 |

| Gene | ID | s1_11 | s1_12 | s1_13 | s1_14 | s1_15 |
|---|---|---|---|---|---|---|
| PDHX | O00330-3 | 0 | 0 | 0 | 0 | 0 |
| PDHX | O00330-2 | 0 | 0 | 0 | 0 | 0 |
| PDIA3 | P30101 | 2264357.44 | 2086435.086 | 2595449.25 | 2634537.04 | 0 |
| PDIA4 | P13667 | 2420089.53 | 1018941.855 | 1982059.086 | 1574909.37 | 0 |
| PDIA5 | Q14554 | 0 | 0 | 0 | 0 | 0 |
| PDIA6 | Q15084-2 | 761785.32 | 1304573.09 | 1526848.524 | 2084502.305 | 0 |
| PDK1 | Q15118-2 | 0 | 0 | 0 | 0 | 0 |
| PDK2 | Q15119-2 | 0 | 0 | 0 | 0 | 0 |
| PDK4 | Q16654 | 0 | 0 | 0 | 0 | 0 |
| PDLIM1 | O00151 | 0 | 0 | 0 | 0 | 0 |
| PDLIM2 | Q96JY6-5 | 0 | 0 | 0 | 0 | 0 |
| PDLIM3 | Q53GG5 | 143537.696 | 217605.11 | 397758.53 | 162372.14 | 102270.99 |
| PDLIM3 | Q53GG5-2 | 141306.244 | 219266.39 | 442108.574 | 164452.14 | 99737.77 |
| PDLIM4 | P50479 | 0 | 55125.344 | 32726.215 | 44259.43 | 0 |
| PDLIM5 | Q96HC4 | 112729.97 | 62821.56 | 0 | 209477.66 | 168612.55 |
| PDLIM5 | Q96HC4-2 | 157037.48 | 123685.337 | 0 | 214326.03 | 203813.81 |
| PDLIM5 | Q96HC4-3 | 112729.97 | 62821.56 | 0 | 214433.34 | 168612.55 |
| PDLIM5 | Q96HC4-4 | 112729.97 | 62821.56 | 0 | 212129.81 | 203813.81 |
| PDLIM5 | Q96HC4-6 | 112729.97 | 62821.56 | 0 | 0 | 203813.81 |
| PDLIM7 | Q9NR12-2 | 0 | 0 | 0 | 0 | 0 |
| PDLIM7 | Q9NR12-6 | 0 | 0 | 0 | 0 | 0 |
| PDLIM7 | Q9NR12-4 | 0 | 0 | 0 | 0 | 0 |
| PDP1 | Q9P0J1-2 | 0 | 0 | 0 | 61849.676 | 0 |
| PDPK1 | O15530-2 | 0 | 0 | 0 | 0 | 0 |
| PDPR | Q8NCN5 | 0 | 221019.87 | 40000.36 | 185889.23 | 0 |
| PDRG1 | Q9NUG6 | 0 | 0 | 0 | 0 | 0 |
| PDS5A | Q29RF7 | 0 | 124510.93 | 0 | 76478.33 | 0 |
| PDS5B | Q9NTI5 | 0 | 116543.89 | 343863 | 176609.23 | 0 |
| PDS5B | Q9NTI5-2 | 0 | 0 | 46679.242 | 0 | 0 |
| PDXDC1 | Q6P996-3 | 0 | 142647.76 | 43636.77 | 118272.484 | 0 |
| PDXDC2P | Q6P474 | 0 | 0 | 0 | 0 | 0 |
| PDXK | O00764 | 242464.64 | 266251.53 | 341215.22 | 389917.47 | 0 |
| PDXK | O00764-2 | 0 | 0 | 0 | 0 | 0 |
| PDXP | Q96GD0 | 0 | 0 | 157007.66 | 84566.56 | 0 |
| PDZRN3 | Q9UPQ7 | 0 | 0 | 40593.9 | 0 | 0 |
| PEA15 | Q15121 | 0 | 149099.24 | 38422.727 | 138679.62 | 0 |
| PEA15 | Q15121-2 | 0 | 0 | 0 | 0 | 0 |
| PEBP1 | P30086 | 6146148.65 | 902920.386 | 7850223.244 | 991905.346 | 0 |
| PECAM1 | P16284-2 | 0 | 0 | 0 | 0 | 0 |
| PEF1 | Q9UBV8 | 0 | 217951.405 | 350232.638 | 240214.435 | 0 |
| PEG10 | Q86TG7 | 0 | 0 | 0 | 0 | 0 |
| PEG3 | Q9GZU2-2 | 0 | 0 | 0 | 0 | 0 |
| PELO | Q9BRX2 | 0 | 0 | 0 | 0 | 0 |

| Gene | ID | s1_11 | s1_12 | s1_13 | s1_14 | s1_15 |
|---|---|---|---|---|---|---|
| PELP1 | Q8IZL8 | 378921.88 | 233746.75 | 457624.866 | 367533.573 | 0 |
| PEPD | P12955-3 | 0 | 114682.86 | 0 | 0 | 0 |
| PERM1 | Q5SV97 | 0 | 0 | 0 | 0 | 0 |
| PERM1 | Q5SV97-3 | 0 | 0 | 0 | 0 | 0 |
| PERP | Q96FX8 | 0 | 0 | 0 | 0 | 0 |
| PES1 | O00541 | 0 | 115658.88 | 0 | 82235.836 | 0 |
| PET117 | Q6UWS5 | 0 | 0 | 0 | 0 | 0 |
| PEX11B | O96011-2 | 0 | 0 | 0 | 0 | 0 |
| PEX19 | P40855 | 0 | 0 | 0 | 0 | 0 |
| PEX5 | P50542-3 | 0 | 0 | 0 | 0 | 0 |
| PFAS | O15067 | 353181.75 | 625568.9 | 372496.957 | 404527.66 | 0 |
| PFDN1 | O60925 | 0 | 0 | 0 | 0 | 0 |
| PFDN2 | Q9UHV9 | 0 | 238399.1 | 346413.56 | 192366.34 | 0 |
| PFDN4 | Q9NQP4 | 316482.53 | 153073.005 | 248588.516 | 137975.95 | 0 |
| PFDN5 | Q99471 | 451180.16 | 266322.53 | 311306.94 | 265248.9 | 0 |
| PFDN6 | O15212 | 0 | 0 | 0 | 0 | 0 |
| PFKFB1 | P16118-2 | 0 | 0 | 0 | 0 | 0 |
| PFKL | P17858 | 80757.664 | 129108.24 | 251971.4 | 136297.36 | 0 |
| PFKM | P08237-3 | 274304.56 | 247756.92 | 388036.84 | 244163.61 | 0 |
| PFKM | P08237-2 | 41393.21 | 35658.133 | 58937.738 | 17087.746 | 0 |
| PFKP | Q01813 | 0 | 82214.59 | 0 | 77538.48 | 0 |
| PFN1 | P07737 | 7790181.94 | 8040500.94 | 9475845.72 | 8517295.04 | 0 |
| PFN2 | P35080 | 679241.4 | 407890.72 | 678895.94 | 358637.25 | 0 |
| PFN2 | P35080-2 | 776999.586 | 517338.62 | 815332.419 | 520190.362 | 0 |
| PGAM1 | P18669 | 1559755.16 | 493257.423 | 2838506.714 | 973657.295 | 0 |
| PGAM2 | P15259 | 0 | 0 | 0 | 0 | 0 |
| PGAM5 | Q96HS1 | 0 | 0 | 0 | 0 | 0 |
| PGAM5 | Q96HS1-2 | 0 | 0 | 0 | 0 | 0 |
| PGAP1 | Q75T13-2 | 0 | 0 | 0 | 0 | 0 |
| PGAP1 | Q75T13 | 0 | 0 | 0 | 0 | 0 |
| PGD | P52209-2 | 807323.4 | 1833372.13 | 1376867.66 | 1515271.86 | 0 |
| PGK1 | P00558 | 6423720.75 | 1934001.375 | 6611330.45 | 2341622.05 | 0 |
| PGK1 | P00558-2 | 35882.613 | 55541.72 | 86609.18 | 111943.71 | 0 |
| PGK2 | P07205 | 770449.54 | 317855.562 | 2171360.498 | 597213.28 | 0 |
| PGLS | O95336 | 469610.97 | 1192438.332 | 838411.245 | 917826 | 0 |
| PGLYRP2 | Q96PD5-2 | 0 | 0 | 0 | 0 | 0 |
| PGM1 | P36871 | 49294.8 | 273421.53 | 600973.345 | 301737.9 | 0 |
| PGM1 | P36871-2 | 0 | 256982.66 | 555190.1 | 293215.5 | 0 |
| PGM2 | Q96G03 | 0 | 252619.55 | 347371.585 | 220828.56 | 0 |
| PGM3 | O95394-4 | 0 | 166796.33 | 163325.1 | 169876.31 | 0 |
| PGM3 | O95394-3 | 0 | 0 | 0 | 0 | 0 |
| PGM5 | Q15124 | 0 | 0 | 0 | 0 | 0 |
| PGM5 | Q15124-2 | 0 | 0 | 0 | 0 | 0 |

| Gene | ID | s1_11 | s1_12 | s1_13 | s1_14 | s1_15 |
|---|---|---|---|---|---|---|
| PGP | A6NDG6 | 0 | 82529.34 | 0 | 62323.508 | 0 |
| PGPEP1 | Q9NXJ5 | 0 | 0 | 0 | 0 | 0 |
| PGRMC1 | O00264 | 0 | 0 | 0 | 0 | 0 |
| PGRMC2 | O15173-2 | 0 | 53512.74 | 279958.34 | 158030.4 | 0 |
| PHACTR4 | Q8IZ21-2 | 0 | 0 | 0 | 0 | 0 |
| PHAX | Q9H814 | 0 | 0 | 0 | 0 | 0 |
| PHB | P35232 | 619032.933 | 403756.442 | 499607.74 | 858696.78 | 119090.94 |
| PHB2 | Q99623 | 501332.03 | 573972.45 | 545657.29 | 1033701.91 | 61682.215 |
| PHC1 | P78364 | 0 | 31500.787 | 0 | 0 | 0 |
| PHC2 | Q8IXK0-2 | 0 | 0 | 0 | 0 | 0 |
| PHF10 | Q8WUB8-2 | 54188.727 | 188545.812 | 41287.754 | 132788.25 | 0 |
| PHF14 | O94880 | 0 | 134407.662 | 0 | 89751.81 | 0 |
| PHF2 | O75151 | 0 | 126196.81 | 0 | 191377.83 | 0 |
| PHF20L1 | A8MW92-2 | 0 | 0 | 0 | 0 | 0 |
| PHF21A | Q96BD5-2 | 0 | 0 | 0 | 0 | 0 |
| PHF23 | Q9BUL5-4 | 0 | 0 | 0 | 0 | 0 |
| PHF3 | Q92576-2 | 0 | 0 | 0 | 0 | 0 |
| PHF5A | Q7RTV0 | 0 | 0 | 0 | 0 | 0 |
| PHF6 | Q8IWS0-3 | 0 | 166957.073 | 0 | 107253.375 | 0 |
| PHF8 | Q9UPP1-2 | 0 | 0 | 0 | 0 | 0 |
| PHGDH | O43175 | 798762.94 | 755812.22 | 898147.035 | 678271.345 | 0 |
| PHIP | Q8WWQ0 | 0 | 113424.924 | 33471.06 | 67715.71 | 0 |
| PHKA1 | P46020-2 | 31937.887 | 0 | 0 | 0 | 0 |
| PHKA2 | P46019 | 0 | 0 | 0 | 0 | 0 |
| PHKB | Q93100-3 | 35457.16 | 0 | 0 | 0 | 0 |
| PHKG1 | Q16816-2 | 29955.656 | 0 | 0 | 0 | 0 |
| PHLDB1 | Q86UU1-2 | 0 | 38619.79 | 0 | 70739.484 | 0 |
| PHLDB2 | Q86SQ0-2 | 0 | 0 | 0 | 0 | 0 |
| PHLDB2 | Q86SQ0 | 0 | 35335.53 | 45807.508 | 0 | 0 |
| PHPT1 | Q9NRX4 | 335334.293 | 315960.72 | 480138.135 | 172038.534 | 0 |
| PHPT1 | Q9NRX4-2 | 0 | 0 | 0 | 0 | 0 |
| PHYHD1 | Q5SRE7-3 | 0 | 0 | 0 | 0 | 0 |
| PHYKPL | Q8IUZ5-3 | 0 | 0 | 0 | 0 | 0 |
| PI16 | Q6UXB8-2 | 0 | 0 | 0 | 0 | 0 |
| PI4KB | Q9UBF8-2 | 0 | 0 | 0 | 0 | 0 |
| PIAS1 | O75925-2 | 0 | 0 | 0 | 0 | 0 |
| PIAS2 | O75928-2 | 0 | 0 | 0 | 0 | 0 |
| PICALM | Q13492-2 | 0 | 222167.216 | 504321.867 | 505414.632 | 0 |
| PIEZO2 | Q9H5I5-2 | 0 | 0 | 0 | 0 | 0 |
| PIGK | Q92643 | 0 | 0 | 29683.068 | 0 | 0 |
| PIGN | O95427 | 0 | 0 | 0 | 0 | 0 |
| PIGQ | Q9BRB3-2 | 0 | 0 | 0 | 0 | 0 |
| PIGR | P01833 | 0 | 0 | 0 | 0 | 0 |

| Gene | ID | s1_11 | s1_12 | s1_13 | s1_14 | s1_15 |
|---|---|---|---|---|---|---|
| PIGS | Q96S52-2 | 0 | 0 | 57274.5 | 0 | 0 |
| PIGT | Q969N2-2 | 0 | 0 | 0 | 0 | 0 |
| PIGT | Q969N2-5 | 0 | 0 | 13968.689 | 0 | 0 |
| PIGU | Q9H490-2 | 0 | 0 | 36383.375 | 0 | 0 |
| PIGW | Q7Z7B1 | 0 | 0 | 0 | 0 | 0 |
| PIGX | Q8TBF5-2 | 0 | 0 | 0 | 0 | 0 |
| PIH1D1 | Q9NWS0 | 0 | 0 | 0 | 0 | 0 |
| PIK3R1 | P27986-4 | 0 | 0 | 0 | 0 | 0 |
| PIK3R4 | Q99570 | 0 | 0 | 0 | 0 | 0 |
| PIN1 | Q13526 | 930117.145 | 350110.18 | 213780.36 | 49968.27 | 0 |
| PIN4 | Q9Y237-2 | 678697.925 | 41115.133 | 0 | 225829.03 | 0 |
| PIP | P12273 | 411211.8 | 0 | 0 | 0 | 111048.805 |
| PIP4K2A | P48426-2 | 0 | 93961.555 | 0 | 97530.77 | 0 |
| PIP4K2B | P78356 | 304394.1 | 242205.542 | 280271.542 | 219168.88 | 0 |
| PIP4K2C | Q8TBX8-3 | 0 | 117061.91 | 0 | 119575.05 | 0 |
| PIP5K1A | Q99755-4 | 0 | 0 | 0 | 0 | 0 |
| PIPSL | A2A3N6 | 0 | 0 | 0 | 0 | 0 |
| PIR | O00625 | 0 | 0 | 0 | 0 | 0 |
| PITHD1 | Q9GZP4-2 | 0 | 220581.52 | 0 | 0 | 0 |
| PITPNA | Q00169 | 183611.62 | 566816.21 | 367457.57 | 433626.12 | 0 |
| PITPNB | P48739-3 | 356909.34 | 190032.42 | 439493.75 | 204096.84 | 0 |
| PITPNB | P48739-2 | 0 | 45293.35 | 58389.754 | 25494.633 | 0 |
| PITRM1 | Q5JRX3-2 | 0 | 116170.77 | 0 | 0 | 0 |
| PITX1 | P78337 | 0 | 0 | 0 | 0 | 0 |
| PITX2 | Q99697-2 | 0 | 0 | 0 | 0 | 0 |
| PITX3 | O75364 | 0 | 0 | 0 | 0 | 0 |
| PJA2 | O43164-2 | 0 | 0 | 0 | 0 | 0 |
| PKD2 | Q13563-3 | 0 | 0 | 46590.668 | 0 | 0 |
| PKHD1L1 | Q86WI1 | 0 | 0 | 0 | 0 | 0 |
| PKIA | P61925 | 0 | 0 | 0 | 0 | 0 |
| PKLR | P30613-2 | 0 | 0 | 0 | 288427.22 | 0 |
| PKLR | P30613 | 0 | 0 | 0 | 0 | 0 |
| PKM | P14618 | 7471067.016 | 5195890.84 | 8054563.11 | 5749398.17 | 3562288.905 |
| PKM | P14618-2 | 4746777.553 | 3802147.73 | 6321682.75 | 4326890.41 | 3340950.39 |
| PKN1 | Q16512-2 | 0 | 0 | 0 | 0 | 0 |
| PKN2 | Q16513-2 | 0 | 0 | 0 | 0 | 0 |
| PKNOX1 | P55347-2 | 0 | 0 | 0 | 0 | 0 |
| PKNOX2 | Q96KN3 | 0 | 0 | 0 | 0 | 0 |
| PKP1 | Q13835-2 | 0 | 0 | 0 | 0 | 0 |
| PKP2 | Q99959-2 | 0 | 0 | 0 | 0 | 0 |
| PKP3 | Q9Y446-2 | 0 | 0 | 0 | 0 | 0 |
| PLA2G15 | Q8NCC3 | 0 | 0 | 0 | 0 | 0 |
| PLA2G4B | P0C869-6 | 0 | 0 | 0 | 0 | 0 |

| Gene | ID | s1_11 | s1_12 | s1_13 | s1_14 | s1_15 |
|---|---|---|---|---|---|---|
| PLA2G4D | Q86XP0 | 0 | 0 | 0 | 0 | 0 |
| PLAA | Q9Y263 | 0 | 152350.28 | 0 | 125457.83 | 0 |
| PLAG1 | Q6DJT9-2 | 0 | 0 | 0 | 0 | 0 |
| PLAG1 | Q6DJT9 | 0 | 0 | 0 | 0 | 0 |
| PLBD1 | Q6P4A8 | 0 | 0 | 0 | 0 | 0 |
| PLCB3 | Q01970-2 | 0 | 74784.46 | 0 | 0 | 0 |
| PLCD1 | P51178 | 0 | 114562.63 | 0 | 0 | 0 |
| PLCD4 | Q9BRC7 | 0 | 0 | 0 | 0 | 0 |
| PLCD4 | Q9BRC7-2 | 0 | 0 | 0 | 0 | 0 |
| PLCG1 | P19174-2 | 0 | 426787.09 | 172367.95 | 291709.44 | 0 |
| PLCG2 | P16885 | 0 | 0 | 0 | 0 | 0 |
| PLCL1 | Q15111 | 0 | 0 | 0 | 0 | 0 |
| PLD2 | O14939-3 | 0 | 0 | 0 | 0 | 0 |
| PLD3 | Q8IV08 | 0 | 0 | 319620.66 | 0 | 0 |
| PLEC | Q15149-6 | 0 | 78267.53 | 254855.88 | 158677.06 | 0 |
| PLEC | Q15149-3 | 136390.07 | 122894.336 | 166249.234 | 129530.884 | 128014.1 |
| PLEC | Q15149-9 | 136390.07 | 122894.336 | 166209.976 | 129530.884 | 128014.1 |
| PLEK | P08567 | 0 | 0 | 0 | 0 | 0 |
| PLEKHA2 | Q9HB19 | 0 | 0 | 0 | 0 | 0 |
| PLEKHA5 | Q9HAU0-2 | 0 | 17167.986 | 0 | 0 | 0 |
| PLEKHO2 | Q8TD55 | 0 | 0 | 0 | 0 | 0 |
| PLG | P00747 | 0 | 0 | 0 | 0 | 0 |
| PLGRKT | Q9HBL7 | 0 | 0 | 0 | 0 | 0 |
| PLIN1 | O60240 | 0 | 0 | 0 | 0 | 0 |
| PLIN2 | Q99541 | 0 | 35257.8 | 0 | 0 | 0 |
| PLIN3 | O60664-4 | 445809.2 | 404547.03 | 680214.2 | 398252.34 | 0 |
| PLIN3 | O60664-3 | 44230.855 | 63689.2 | 88292.766 | 102837.11 | 0 |
| PLIN4 | Q96Q06-2 | 26818.59 | 0 | 0 | 0 | 0 |
| PLIN5 | Q00G26 | 0 | 0 | 0 | 0 | 0 |
| PLK1 | P53350 | 0 | 0 | 0 | 0 | 0 |
| PLN | P26678 | 0 | 0 | 0 | 0 | 0 |
| PLOD1 | Q02809-2 | 0 | 411891.286 | 738054.544 | 673547.274 | 0 |
| PLOD2 | O00469-2 | 0 | 83419.87 | 239137.89 | 133388.97 | 0 |
| PLOD3 | O60568 | 0 | 228220.396 | 59718.508 | 321505.285 | 0 |
| PLP2 | Q04941 | 0 | 0 | 0 | 0 | 0 |
| PLPBP | O94903 | 208429.06 | 242412.086 | 182101.3 | 168140.61 | 0 |
| PLPP1 | O14494-2 | 0 | 0 | 0 | 0 | 0 |
| PLPP3 | O14495 | 0 | 0 | 0 | 0 | 0 |
| PLRG1 | O43660 | 86631.195 | 156792.844 | 0 | 122906.81 | 0 |
| PLRG1 | O43660-2 | 0 | 0 | 0 | 0 | 0 |
| PLS3 | P13797 | 271395.7 | 532856.345 | 645605.75 | 471207.9 | 0 |
| PLS3 | P13797-2 | 0 | 0 | 46045.47 | 37933.457 | 0 |
| PLSCR1 | O15162-2 | 0 | 0 | 0 | 0 | 0 |

| Gene | ID | s1_11 | s1_12 | s1_13 | s1_14 | s1_15 |
|---|---|---|---|---|---|---|
| PLSCR3 | Q9NRY6 | 0 | 0 | 0 | 0 | 0 |
| PLTP | P55058-2 | 0 | 0 | 0 | 0 | 0 |
| PLVAP | Q9BX97 | 0 | 0 | 0 | 0 | 0 |
| PLXDC2 | Q6UX71 | 0 | 0 | 0 | 0 | 0 |
| PLXDC2 | Q6UX71-2 | 0 | 0 | 0 | 0 | 0 |
| PLXNA4 | Q9HCM2 | 0 | 0 | 0 | 0 | 0 |
| PLXNB2 | O15031 | 148079.44 | 146880.558 | 215609.19 | 142132.67 | 0 |
| PLXNC1 | O60486 | 0 | 0 | 0 | 0 | 0 |
| PLXND1 | Q9Y4D7 | 0 | 0 | 0 | 0 | 0 |
| PM20D2 | Q8IYS1 | 0 | 0 | 0 | 0 | 0 |
| PMEL | P40967-2 | 0 | 0 | 0 | 0 | 0 |
| PMF1 | Q6P1K2-3 | 0 | 0 | 0 | 0 | 0 |
| PMF1 | Q6P1K2-4 | 0 | 0 | 0 | 0 | 0 |
| PML | P29590 | 0 | 0 | 0 | 0 | 0 |
| PML | P29590-11 | 0 | 0 | 0 | 0 | 0 |
| PMM2 | O15305-2 | 0 | 0 | 0 | 0 | 0 |
| PMPCA | Q10713 | 0 | 109591.695 | 0 | 112418.87 | 0 |
| PMPCB | O75439 | 0 | 186060.403 | 39102.164 | 159790.02 | 0 |
| PMS1 | P54277-2 | 0 | 0 | 0 | 0 | 0 |
| PMVK | Q15126 | 0 | 110385.58 | 0 | 120854.59 | 0 |
| PNKD | Q8N490-2 | 0 | 0 | 0 | 0 | 0 |
| PNKP | Q96T60 | 0 | 141877.2 | 0 | 0 | 0 |
| PNN | Q9H307 | 0 | 0 | 0 | 0 | 0 |
| PNO1 | Q9NRX1 | 0 | 0 | 0 | 0 | 0 |
| PNP | P00491 | 261107.92 | 174850.77 | 284873.44 | 205611.34 | 0 |
| PNPLA6 | Q8IY17-2 | 0 | 0 | 0 | 0 | 0 |
| PNPO | Q9NVS9-3 | 0 | 0 | 0 | 0 | 0 |
| PNPT1 | Q8TCS8 | 0 | 100901.01 | 0 | 110029.016 | 0 |
| PODXL | O00592-2 | 0 | 0 | 0 | 0 | 0 |
| POF1B | Q8WVV4-1 | 0 | 0 | 0 | 0 | 0 |
| POFUT1 | Q9H488 | 0 | 133155.2 | 411581.75 | 153110.61 | 0 |
| POFUT1 | Q9H488-2 | 0 | 0 | 0 | 0 | 0 |
| POFUT2 | Q9Y2G5 | 0 | 0 | 0 | 0 | 0 |
| POGLUT1 | Q8NBL1 | 0 | 0 | 0 | 0 | 0 |
| POGLUT2 | Q6UW63 | 0 | 215322.52 | 267967.2 | 266809.88 | 0 |
| POGLUT3 | Q7Z4H8 | 231011.77 | 303556.7 | 615754.74 | 394994.976 | 0 |
| POGZ | Q7Z3K3-2 | 64059.39 | 237225.313 | 277680.542 | 249589.844 | 0 |
| POLA1 | P09884 | 0 | 0 | 0 | 0 | 0 |
| POLA2 | Q14181 | 0 | 0 | 0 | 0 | 0 |
| POLB | P06746 | 238412.22 | 73679.85 | 0 | 83943.59 | 0 |
| POLD1 | P28340 | 0 | 278166.447 | 43931.37 | 149960.78 | 0 |
| POLD2 | P49005 | 0 | 0 | 0 | 0 | 0 |
| POLD3 | Q15054 | 0 | 0 | 0 | 0 | 0 |

| Gene | ID | s1_11 | s1_12 | s1_13 | s1_14 | s1_15 |
| --- | --- | --- | --- | --- | --- | --- |
| POLDIP2 | Q9Y2S7 | 0 | 0 | 0 | 0 | 0 |
| POLDIP3 | Q9BY77-2 | 67536.68 | 53314.04 | 56538.223 | 55812.22 | 0 |
| POLE2 | P56282-2 | 0 | 0 | 0 | 0 | 0 |
| POLE3 | Q9NRF9 | 0 | 0 | 0 | 0 | 0 |
| POLI | Q9UNA4 | 0 | 0 | 0 | 0 | 0 |
| POLR1A | O95602 | 0 | 92092.33 | 0 | 80219.97 | 0 |
| POLR1C | O15160 | 329228.1 | 153231.08 | 325882.94 | 194750.89 | 0 |
| POLR1C | O15160-2 | 0 | 0 | 0 | 0 | 0 |
| POLR1E | Q9GZS1-1 | 0 | 0 | 0 | 0 | 0 |
| POLR1F | Q3B726 | 0 | 0 | 0 | 0 | 0 |
| POLR2A | P24928 | 0 | 200911.295 | 239659.665 | 248542.771 | 0 |
| POLR2B | P30876 | 0 | 154986.734 | 0 | 95208.95 | 0 |
| POLR2C | P19387 | 345318.683 | 319607.706 | 247287.115 | 309681.546 | 0 |
| POLR2D | O15514 | 0 | 142935.81 | 0 | 0 | 0 |
| POLR2E | P19388 | 0 | 891786.5 | 0 | 0 | 0 |
| POLR2G | P62487 | 0 | 67003.07 | 0 | 69036.125 | 0 |
| POLR2H | P52434 | 766252.4 | 359722.297 | 288567.765 | 348906.84 | 0 |
| POLR2H | P52434-4 | 0 | 0 | 0 | 0 | 0 |
| POLR2I | P36954 | 0 | 0 | 0 | 0 | 0 |
| POLR2J | P52435 | 0 | 0 | 0 | 0 | 0 |
| POLR2K | P53803 | 0 | 0 | 0 | 0 | 0 |
| POLR2M | P0CAP2-3 | 0 | 0 | 0 | 0 | 0 |
| POLR2M | Q6EEV4-2 | 0 | 0 | 0 | 0 | 0 |
| POLR2M | P0CAP2-2 | 0 | 0 | 0 | 0 | 0 |
| POLR3A | O14802 | 0 | 0 | 0 | 0 | 0 |
| POLR3B | Q9NW08-2 | 0 | 0 | 0 | 0 | 0 |
| POLR3C | Q9BUI4 | 0 | 83959.36 | 0 | 73965.04 | 0 |
| POLR3D | P05423 | 0 | 0 | 0 | 0 | 0 |
| POM121B | A6NF01 | 0 | 0 | 0 | 0 | 0 |
| POMGNT1 | Q8WZA1-2 | 0 | 0 | 0 | 0 | 0 |
| POMGNT2 | Q8NAT1 | 0 | 0 | 0 | 0 | 0 |
| POMK | Q9H5K3 | 0 | 0 | 0 | 0 | 0 |
| POMT1 | Q9Y6A1-2 | 0 | 0 | 0 | 0 | 0 |
| PON1 | P27169 | 0 | 0 | 0 | 0 | 0 |
| PON2 | Q15165-1 | 0 | 0 | 0 | 0 | 0 |
| POR | P16435 | 0 | 132758.9 | 280535.717 | 141302.12 | 0 |
| POSTN | Q15063 | 0 | 694415.04 | 1822920.66 | 1490518.19 | 0 |
| POSTN | Q15063-3 | 0 | 100932.59 | 383097.03 | 360294.22 | 0 |
| POTEE | Q6S8J3 | 77413052.88 | 87297887.5 | 100027022.6 | 43407293.8 | 4483569.8 |
| POTEF | A5A3E0 | 61509287.56 | 9865244.8 | 46575269.06 | 14035593.8 | 2220221.9 |
| POTEI | P0CG38 | 1284968.855 | 1527832.419 | 3730785.295 | 502656.149 | 1167444.16 |
| POTEJ | P0CG39 | 3896023.876 | 1036589.47 | 4468050.616 | 691289.96 | 633631.4 |
| POTEKP | Q9BYX7 | 69219237 | 7069715 | 92405481.7 | 13142113.5 | 1356230.2 |

| Gene | ID | s1_11 | s1_12 | s1_13 | s1_14 | s1_15 |
|---|---|---|---|---|---|---|
| POU2F1 | P14859-2 | 0 | 85957.805 | 0 | 72489.05 | 0 |
| PPA1 | Q15181 | 1236032.236 | 359471.21 | 633649.838 | 423062.25 | 0 |
| PPA2 | Q9H2U2-2 | 0 | 63038.17 | 0 | 0 | 0 |
| PPAN | Q9NQ55-2 | 0 | 0 | 0 | 0 | 0 |
| PPAT | Q06203 | 0 | 0 | 0 | 0 | 0 |
| PPCS | Q9HAB8-2 | 0 | 0 | 0 | 0 | 0 |
| PPDPF | Q9H3Y8-2 | 0 | 0 | 0 | 0 | 0 |
| PPDPF | Q9H3Y8 | 0 | 0 | 0 | 0 | 0 |
| PPFIA1 | Q13136-2 | 0 | 0 | 0 | 0 | 0 |
| PPFIA3 | O75145-2 | 0 | 0 | 0 | 0 | 0 |
| PPFIA4 | O75335 | 0 | 0 | 0 | 0 | 0 |
| PPFIBP1 | Q86W92-2 | 0 | 111527.66 | 181906.85 | 75289.7 | 0 |
| PPFIBP2 | Q8ND30-2 | 0 | 0 | 0 | 0 | 0 |
| PPHLN1 | Q8NEY8-2 | 0 | 0 | 0 | 0 | 0 |
| PPIA | P62937 | 5438644.78 | 2954108.294 | 6358532.33 | 3631144.99 | 0 |
| PPIAL4C | A0A0B4J2A2 | 2536737.8 | 153755.5 | 0 | 231211.61 | 0 |
| PPIB | P23284 | 0 | 164202.147 | 614514.022 | 72499.78 | 0 |
| PPIC | P45877 | 0 | 0 | 0 | 0 | 0 |
| PPID | Q08752 | 383884.5 | 188837.77 | 0 | 167103.11 | 0 |
| PPIE | Q9UNP9-2 | 284169.25 | 157210.77 | 0 | 128225.375 | 0 |
| PPIF | P30405 | 0 | 0 | 0 | 0 | 0 |
| PPIF | P30405-2 | 0 | 0 | 0 | 0 | 0 |
| PPIG | Q13427-2 | 95478.125 | 265755.68 | 203210.627 | 153966.03 | 0 |
| PPIH | O43447 | 0 | 180813.69 | 0 | 229677.1 | 0 |
| PPIH | O43447-2 | 0 | 34123.523 | 41211.363 | 0 | 0 |
| PPIL1 | Q9Y3C6 | 0 | 0 | 0 | 0 | 0 |
| PPIL2 | Q13356-2 | 0 | 104991.516 | 0 | 89951.45 | 0 |
| PPIL2 | Q13356 | 0 | 0 | 0 | 0 | 0 |
| PPIL3 | Q9H2H8 | 0 | 84268.91 | 204676.36 | 199733.6 | 0 |
| PPIL3 | Q9H2H8-2 | 0 | 0 | 0 | 0 | 0 |
| PPIL4 | Q8WUA2 | 0 | 240488.12 | 0 | 173863.66 | 0 |
| PPIP5K2 | O43314-2 | 0 | 0 | 0 | 0 | 0 |
| PPL | O60437 | 0 | 0 | 0 | 0 | 0 |
| PPM1A | P35813-3 | 0 | 0 | 0 | 0 | 0 |
| PPM1B | O75688-2 | 0 | 0 | 0 | 0 | 0 |
| PPM1F | P49593 | 192292.52 | 89163.555 | 303352.5 | 85670.24 | 0 |
| PPM1G | O15355 | 586090.75 | 0 | 296211.72 | 0 | 0 |
| PPME1 | Q9Y570-4 | 0 | 264907.22 | 0 | 241711.98 | 0 |
| PPME1 | Q9Y570-2 | 0 | 0 | 0 | 0 | 0 |
| PPP1CA | P62136 | 343989.22 | 940307.9 | 506171.9 | 567813.4 | 0 |
| PPP1CB | P62140 | 559257.3 | 860910.885 | 926488.372 | 788723.24 | 0 |
| PPP1CC | P36873-2 | 373795.8 | 993706.29 | 623600.046 | 671937.471 | 0 |
| PPP1R10 | Q96QC0 | 0 | 0 | 0 | 0 | 0 |

| Gene | ID | s1_11 | s1_12 | s1_13 | s1_14 | s1_15 |
|---|---|---|---|---|---|---|
| PPP1R11 | O60927 | 0 | 245603.86 | 0 | 159752.8 | 0 |
| PPP1R12A | O14974 | 0 | 94545.375 | 0 | 116997.195 | 0 |
| PPP1R12B | O60237-6 | 0 | 0 | 0 | 0 | 0 |
| PPP1R12C | Q9BZL4-4 | 0 | 0 | 0 | 0 | 0 |
| PPP1R14A | Q96A00-2 | 0 | 0 | 0 | 0 | 0 |
| PPP1R14B | Q96C90 | 0 | 447936.56 | 147268.62 | 309801 | 0 |
| PPP1R14C | Q8TAE6 | 0 | 0 | 0 | 0 | 0 |
| PPP1R18 | Q6NYC8 | 0 | 0 | 0 | 0 | 0 |
| PPP1R2 | P41236 | 0 | 0 | 0 | 0 | 0 |
| PPP1R21 | Q6ZMI0 | 0 | 52518.14 | 0 | 0 | 0 |
| PPP1R27 | Q86WC6 | 0 | 0 | 0 | 0 | 0 |
| PPP1R3A | Q16821 | 0 | 0 | 0 | 0 | 0 |
| PPP1R7 | Q15435 | 306438.3 | 174466.17 | 323008.25 | 224228.48 | 0 |
| PPP1R7 | Q15435-2 | 0 | 36253.89 | 45171.62 | 77652.48 | 0 |
| PPP1R8 | Q12972 | 778737.82 | 352783.866 | 500055.32 | 375174.246 | 0 |
| PPP1R8 | Q12972-2 | 0 | 0 | 0 | 0 | 0 |
| PPP1R9B | Q96SB3 | 49171.145 | 125984.866 | 0 | 132636.4 | 0 |
| PPP2CA | P67775 | 672712.4 | 549027.124 | 745232 | 358629.22 | 0 |
| PPP2CB | P62714 | 672712.4 | 485904.28 | 745232 | 358629.22 | 0 |
| PPP2R1A | P30153 | 841403.44 | 651813.95 | 808510.382 | 798026.229 | 0 |
| PPP2R2A | P63151 | 49132.184 | 266608.736 | 49296.246 | 230533.08 | 0 |
| PPP2R2A | P63151-2 | 0 | 0 | 0 | 0 | 0 |
| PPP2R5A | Q15172 | 0 | 0 | 0 | 0 | 0 |
| PPP2R5C | Q13362-4 | 0 | 271338.12 | 0 | 0 | 0 |
| PPP2R5D | Q14738-2 | 0 | 121257.625 | 0 | 134924.2 | 0 |
| PPP2R5E | Q16537-2 | 0 | 0 | 0 | 0 | 0 |
| PPP3CA | Q08209 | 0 | 177328.39 | 146002.73 | 0 | 0 |
| PPP3CB | P16298-4 | 0 | 0 | 0 | 0 | 0 |
| PPP3CB | P16298-2 | 0 | 0 | 0 | 0 | 0 |
| PPP3R1 | P63098 | 0 | 151612.58 | 0 | 141623.75 | 0 |
| PPP4C | P60510 | 396262.22 | 218360.08 | 342018.033 | 176787.48 | 0 |
| PPP4R1 | Q8TF05-2 | 0 | 107770.875 | 0 | 66598.8 | 0 |
| PPP4R2 | Q9NY27 | 0 | 0 | 0 | 0 | 0 |
| PPP4R3A | Q6IN85-2 | 0 | 103838.39 | 0 | 101668.83 | 0 |
| PPP5C | P53041 | 291583.84 | 212538.39 | 309132.94 | 218510 | 0 |
| PPP6C | O00743-3 | 0 | 0 | 0 | 0 | 0 |
| PPP6R1 | Q9UPN7 | 0 | 0 | 0 | 0 | 0 |
| PPP6R3 | Q5H9R7-2 | 0 | 82049.05 | 0 | 49364.215 | 0 |
| PPT1 | P50897 | 175730.97 | 379992.62 | 310174.94 | 306203.25 | 0 |
| PPTC7 | Q8NI37 | 0 | 0 | 0 | 0 | 0 |
| PPWD1 | Q96BP3 | 0 | 82790.586 | 0 | 83157.516 | 0 |
| PQBP1 | O60828-2 | 0 | 0 | 0 | 0 | 0 |
| PRAF2 | O60831 | 0 | 149218.78 | 37484.887 | 170793.19 | 0 |

| Gene | ID | s1_11 | s1_12 | s1_13 | s1_14 | s1_15 |
|---|---|---|---|---|---|---|
| PRAMEF14 | Q5SWL7 | 0 | 0 | 0 | 0 | 0 |
| PRCC | Q92733 | 0 | 0 | 0 | 0 | 0 |
| PRCP | P42785-2 | 0 | 200183.19 | 152102.52 | 219604.44 | 0 |
| PRDM11 | Q9NQV5-2 | 0 | 0 | 0 | 0 | 0 |
| PRDM16 | Q9HAZ2-2 | 0 | 0 | 0 | 0 | 0 |
| PRDX1 | Q06830 | 573891.45 | 354545.48 | 481327.614 | 412528.985 | 0 |
| PRDX2 | P32119 | 5904039.78 | 2229363.987 | 4170580.68 | 2520124.16 | 0 |
| PRDX3 | P30048 | 2297863.5 | 440849.25 | 2007394.2 | 610925.5 | 0 |
| PRDX3 | P30048-2 | 187891.905 | 142713.712 | 148612.64 | 241551.37 | 0 |
| PRDX4 | Q13162 | 1087141.83 | 298231.446 | 1916061.934 | 528041.659 | 0 |
| PRDX5 | P30044-2 | 868622.6 | 683722.66 | 932816.773 | 771310.2 | 0 |
| PRDX6 | P30041 | 4778821.387 | 3317789.61 | 7291589.384 | 4200598.35 | 0 |
| PREB | Q9HCU5 | 0 | 0 | 23952.053 | 0 | 0 |
| PRELP | P51888 | 0 | 28830.797 | 236706.15 | 69692.6 | 0 |
| PREP | P48147 | 482652.03 | 484701.633 | 658046.575 | 569799.15 | 0 |
| PREPL | Q4J6C6-4 | 0 | 0 | 0 | 98996.52 | 0 |
| PREX1 | Q8TCU6-3 | 0 | 200479.11 | 104867.25 | 90441.92 | 0 |
| PRG2 | P13727 | 0 | 0 | 0 | 0 | 0 |
| PRH1 | P02810 | 0 | 0 | 0 | 0 | 0 |
| PRIM1 | P49642 | 0 | 0 | 0 | 0 | 0 |
| PRKAA1 | Q13131-2 | 0 | 91229.79 | 0 | 0 | 0 |
| PRKAA2 | P54646 | 0 | 0 | 0 | 0 | 0 |
| PRKAB1 | Q9Y478 | 0 | 95306.81 | 0 | 0 | 0 |
| PRKAB2 | O43741 | 0 | 0 | 0 | 0 | 0 |
| PRKACA | P17612-2 | 0 | 546245.75 | 261064.11 | 293462.94 | 0 |
| PRKACB | P22694-2 | 0 | 180110.38 | 0 | 128893.48 | 0 |
| PRKAG1 | P54619-3 | 0 | 138950.92 | 0 | 136518.73 | 0 |
| PRKAG1 | P54619-2 | 0 | 0 | 0 | 0 | 0 |
| PRKAG3 | Q9UGI9-2 | 0 | 0 | 0 | 0 | 0 |
| PRKAR1A | P10644 | 658026.89 | 600381.71 | 805437.97 | 697975.053 | 0 |
| PRKAR1B | P31321 | 0 | 131761.11 | 0 | 131331.44 | 0 |
| PRKAR2A | P13861-2 | 204788.6 | 159118.584 | 308393.88 | 139133.39 | 0 |
| PRKAR2B | P31323 | 237144.95 | 0 | 236671.77 | 94320.95 | 0 |
| PRKCA | P17252 | 0 | 54266.65 | 0 | 79984.62 | 0 |
| PRKCD | Q05655 | 0 | 0 | 0 | 0 | 0 |
| PRKCE | Q02156 | 0 | 0 | 0 | 0 | 0 |
| PRKCI | P41743 | 0 | 0 | 0 | 0 | 0 |
| PRKCQ | Q04759-2 | 0 | 0 | 0 | 0 | 0 |
| PRKCSH | P14314-2 | 1957346.04 | 127537.29 | 1164726.684 | 528150.106 | 0 |
| PRKD2 | Q9BZL6-2 | 0 | 0 | 0 | 0 | 0 |
| PRKDC | P78527 | 698275.94 | 520389.77 | 1140674.323 | 594138.495 | 0 |
| PRKG1 | Q13976 | 0 | 0 | 0 | 0 | 0 |
| PRKRA | O75569-2 | 0 | 113964.19 | 0 | 90459 | 0 |

| Gene | ID | s1_11 | s1_12 | s1_13 | s1_14 | s1_15 |
|---|---|---|---|---|---|---|
| PRMT1 | Q99873-3 | 594389.4 | 553190.4 | 565514.647 | 587295.688 | 0 |
| PRMT5 | O14744-5 | 0 | 184938.89 | 241352.64 | 160282.89 | 0 |
| PRMT5 | O14744-2 | 0 | 41039.742 | 0 | 0 | 0 |
| PRMT6 | Q96LA8 | 0 | 0 | 0 | 0 | 0 |
| PRNP | P04156 | 0 | 0 | 0 | 0 | 0 |
| PROB1 | E7EW31 | 0 | 0 | 0 | 0 | 0 |
| PROC | P04070-2 | 0 | 0 | 0 | 0 | 0 |
| PROCR | Q9UNN8 | 0 | 0 | 0 | 0 | 0 |
| PROM1 | O43490-2 | 0 | 0 | 0 | 0 | 0 |
| PROS1 | P07225 | 0 | 0 | 0 | 0 | 0 |
| PRPF18 | Q99633 | 0 | 0 | 0 | 0 | 0 |
| PRPF19 | Q9UMS4 | 2174805.42 | 1104786.042 | 1385844.03 | 1201843.26 | 0 |
| PRPF3 | O43395 | 76803.38 | 207870.846 | 45251.703 | 148497.45 | 0 |
| PRPF31 | Q8WWY3 | 335583.793 | 453213.9 | 394203.986 | 402461.007 | 0 |
| PRPF38A | Q8NAV1 | 0 | 0 | 0 | 0 | 0 |
| PRPF38B | Q5VTL8-2 | 0 | 0 | 0 | 0 | 0 |
| PRPF39 | Q86UA1 | 0 | 0 | 0 | 0 | 0 |
| PRPF4 | O43172-2 | 60299.39 | 182824.874 | 303157.184 | 160970.69 | 0 |
| PRPF40A | O75400-2 | 180908.03 | 199144.38 | 201497.89 | 248059.392 | 0 |
| PRPF40A | O75400 | 140901.12 | 88379.53 | 108000.63 | 99387.07 | 0 |
| PRPF4B | Q13523 | 82465.84 | 169637.13 | 300007.4 | 185810.92 | 0 |
| PRPF6 | O94906-2 | 0 | 96310.676 | 19352.23 | 48268.188 | 0 |
| PRPF8 | Q6P2Q9 | 599544.9 | 324420.2 | 624259.588 | 431427.445 | 0 |
| PRPH | P41219-2 | 1176786.094 | 2384065.02 | 7652301.6 | 5736926.4 | 69398.21 |
| PRPS1 | P60891 | 67914.086 | 112287.11 | 195233.878 | 135735.14 | 0 |
| PRPS2 | P11908-2 | 292873.78 | 132313.42 | 293227.792 | 159953.304 | 0 |
| PRPSAP1 | Q14558-2 | 0 | 81563.234 | 0 | 79030.7 | 0 |
| PRPSAP2 | O60256-2 | 0 | 157741.6 | 253798.78 | 191293.58 | 0 |
| PRR12 | Q9ULL5 | 0 | 0 | 0 | 0 | 0 |
| PRR12 | Q9ULL5-2 | 0 | 0 | 0 | 0 | 0 |
| PRR25 | Q96S07 | 0 | 0 | 0 | 0 | 0 |
| PRR32 | B1ATL7 | 0 | 0 | 0 | 0 | 0 |
| PRR33 | A8MZF0 | 0 | 0 | 0 | 0 | 0 |
| PRR4 | Q16378 | 0 | 0 | 0 | 0 | 0 |
| PRRC1 | Q96M27-2 | 0 | 37770.79 | 203685.632 | 97556.67 | 0 |
| PRRC2A | P48634-2 | 0 | 0 | 0 | 0 | 0 |
| PRRC2B | Q5JSZ5-5 | 0 | 52809.18 | 0 | 0 | 0 |
| PRRC2C | Q9Y520-3 | 33143.93 | 101818.035 | 40365.195 | 0 | 0 |
| PRRC2C | Q9Y520-2 | 0 | 0 | 0 | 0 | 0 |
| PRRX1 | P54821-2 | 0 | 0 | 0 | 0 | 0 |
| PRRX2 | Q99811 | 0 | 0 | 0 | 0 | 0 |
| PRSS1 | P07477 | 0 | 0 | 0 | 0 | 637902.56 |
| PRSS3 | P35030-2 | 0 | 0 | 0 | 0 | 0 |

| Gene | ID | s1_11 | s1_12 | s1_13 | s1_14 | s1_15 |
|---|---|---|---|---|---|---|
| PRTFDC1 | Q9NRG1 | 0 | 166084.92 | 0 | 0 | 0 |
| PRTG | Q2VWP7 | 0 | 0 | 0 | 0 | 0 |
| PRTN3 | P24158 | 0 | 0 | 0 | 0 | 0 |
| PRUNE1 | Q86TP1-2 | 0 | 0 | 0 | 0 | 0 |
| PRX | Q9BXM0-3 | 0 | 0 | 0 | 0 | 0 |
| PRXL2A | Q9BRX8-2 | 358179.4 | 207526.916 | 506353.932 | 280217.719 | 0 |
| PRXL2B | Q8TBF2-2 | 0 | 119364.85 | 0 | 84179.95 | 0 |
| PSAP | P07602-2 | 0 | 0 | 0 | 0 | 0 |
| PSAT1 | Q9Y617 | 419691.75 | 200962.08 | 537657.8 | 182885.78 | 0 |
| PSAT1 | Q9Y617-2 | 0 | 0 | 0 | 0 | 0 |
| PSEN1 | P49768-2 | 0 | 0 | 0 | 0 | 0 |
| PSIP1 | O75475 | 2052981.09 | 2588764.67 | 1434293.66 | 2417577.172 | 0 |
| PSMA1 | P25786-2 | 49178.402 | 374421.492 | 232497.24 | 293944.344 | 0 |
| PSMA2 | P25787 | 1125893.7 | 1139704.17 | 1058516.797 | 1472154.741 | 0 |
| PSMA3 | P25788-2 | 0 | 614262.4 | 0 | 720140.94 | 0 |
| PSMA4 | P25789 | 400141.47 | 625474.105 | 408543.206 | 315345.197 | 0 |
| PSMA5 | P28066 | 822433.06 | 832553.714 | 1072575.9 | 1217379.39 | 0 |
| PSMA6 | P60900 | 733311.11 | 799718.18 | 812632.37 | 753791.28 | 0 |
| PSMA6 | P60900-2 | 0 | 0 | 34138.04 | 62250.156 | 0 |
| PSMA7 | O14818 | 1319434.188 | 478007.834 | 1155370.82 | 647158.155 | 0 |
| PSMB1 | P20618 | 666780.6 | 248742.36 | 713691.4 | 379947.81 | 0 |
| PSMB10 | P40306 | 0 | 0 | 0 | 0 | 0 |
| PSMB2 | P49721 | 0 | 716200.01 | 781093.92 | 618779.2 | 0 |
| PSMB3 | P49720 | 1315598.51 | 1076791.42 | 1228249.397 | 1433280.57 | 0 |
| PSMB4 | P28070 | 1087630.885 | 515958.11 | 874741.22 | 807576.001 | 0 |
| PSMB5 | P28074 | 795881.87 | 781357.35 | 717305.85 | 798360.13 | 0 |
| PSMB5 | P28074-3 | 0 | 0 | 26302.352 | 52099.184 | 0 |
| PSMB6 | P28072 | 0 | 251610.54 | 292686.428 | 246631.81 | 0 |
| PSMB7 | Q99436 | 894159.598 | 492682.82 | 377829.938 | 624725.44 | 0 |
| PSMB8 | P28062 | 0 | 0 | 0 | 0 | 0 |
| PSMC1 | P62191 | 600620.48 | 442519.274 | 580326.517 | 670291.184 | 0 |
| PSMC2 | P35998 | 739338.67 | 710037.57 | 713631.39 | 696679.75 | 0 |
| PSMC3 | P17980 | 745541.5 | 415351.75 | 456026.418 | 544975.392 | 0 |
| PSMC4 | P43686 | 765688.155 | 318208.36 | 453325.95 | 412554.055 | 0 |
| PSMC4 | P43686-2 | 0 | 0 | 0 | 23342.988 | 0 |
| PSMC5 | P62195 | 508887.7 | 277064.28 | 385641.25 | 326890.1 | 0 |
| PSMC5 | P62195-2 | 59189.184 | 60005.387 | 65362.836 | 107794.156 | 0 |
| PSMC6 | P62333 | 842812.89 | 406153.204 | 646342.884 | 662193.163 | 0 |
| PSMD1 | Q99460-2 | 377906.34 | 295706.22 | 615631.533 | 357695.89 | 0 |
| PSMD10 | O75832 | 414560.38 | 166592.551 | 379421.61 | 266176.75 | 0 |
| PSMD11 | O00231 | 329811.8 | 207691.81 | 402605.88 | 212239.31 | 0 |
| PSMD11 | O00231-2 | 0 | 38796.082 | 46229.113 | 86667.016 | 0 |
| PSMD12 | O00232 | 160905.45 | 344618.74 | 375535.523 | 410982.094 | 0 |

| Gene | ID | s1_11 | s1_12 | s1_13 | s1_14 | s1_15 |
| --- | --- | --- | --- | --- | --- | --- |
| PSMD12 | O00232-2 | 0 | 0 | 0 | 0 | 0 |
| PSMD13 | Q9UNM6 | 338345.47 | 133745.06 | 306991.47 | 148584.17 | 0 |
| PSMD14 | O00487 | 0 | 918929.07 | 402389.74 | 665106.44 | 0 |
| PSMD2 | Q13200 | 448831.34 | 522886.16 | 558596.225 | 408245.228 | 0 |
| PSMD3 | O43242 | 323545.6 | 203918.94 | 284470.704 | 154811.45 | 0 |
| PSMD4 | P55036 | 1289412.02 | 387721.57 | 989612.1 | 511824.41 | 0 |
| PSMD5 | Q16401 | 301093.28 | 435115.62 | 593112.6 | 333876.56 | 0 |
| PSMD5 | Q16401-2 | 0 | 0 | 31593.918 | 41463.363 | 0 |
| PSMD6 | Q15008 | 0 | 109723.95 | 124838.2 | 135645.06 | 0 |
| PSMD6 | Q15008-4 | 0 | 0 | 0 | 0 | 0 |
| PSMD7 | P51665 | 293536.16 | 331836.93 | 62662.42 | 261645.28 | 0 |
| PSMD8 | P48556 | 0 | 399149.97 | 0 | 0 | 0 |
| PSMD9 | O00233 | 0 | 0 | 0 | 0 | 0 |
| PSME1 | Q06323 | 415041.47 | 333772.347 | 449616.445 | 388137.1 | 0 |
| PSME2 | Q9UL46 | 209582.8 | 251032.38 | 285737.28 | 300918.1 | 0 |
| PSME3 | P61289-2 | 670341.75 | 165467.92 | 391188.53 | 222882.16 | 0 |
| PSME3IP1 | Q9GZU8 | 0 | 0 | 0 | 0 | 0 |
| PSMF1 | Q92530 | 267825.61 | 197097.33 | 267544.087 | 163533.333 | 0 |
| PSMG1 | O95456-2 | 0 | 87744.484 | 58705.625 | 0 | 0 |
| PSMG3 | Q9BT73 | 0 | 0 | 0 | 0 | 0 |
| PSMG4 | Q5JS54-2 | 0 | 0 | 0 | 0 | 0 |
| PSPC1 | Q8WXF1 | 746472.36 | 236693.25 | 689688.71 | 421031.74 | 0 |
| PSPC1 | Q8WXF1-2 | 0 | 73587.34 | 62144.27 | 75179.17 | 0 |
| PSPH | P78330 | 0 | 119437.164 | 0 | 0 | 0 |
| PSRC1 | Q6PGN9-2 | 0 | 0 | 0 | 0 | 0 |
| PTBP1 | P26599-2 | 3157113.96 | 7088724.703 | 5020359.93 | 6778858.4 | 0 |
| PTBP2 | Q9UKA9-2 | 512215.38 | 290427.34 | 0 | 234464.72 | 0 |
| PTBP3 | O95758-1 | 0 | 430668.12 | 127671.53 | 206901.02 | 0 |
| PTCD3 | Q96EY7 | 0 | 0 | 0 | 0 | 0 |
| PTDSS1 | P48651 | 0 | 0 | 66548.445 | 0 | 0 |
| PTDSS2 | Q9BVG9 | 0 | 0 | 0 | 0 | 0 |
| PTER | Q96BW5-2 | 0 | 0 | 0 | 0 | 0 |
| PTGDS | P41222 | 0 | 0 | 0 | 0 | 0 |
| PTGES2 | Q9H7Z7 | 0 | 173397.83 | 0 | 181739.89 | 0 |
| PTGES3 | Q15185-4 | 378159.87 | 0 | 0 | 0 | 0 |
| PTGES3 | Q15185-2 | 0 | 0 | 0 | 0 | 0 |
| PTGFRN | Q9P2B2 | 0 | 75975.805 | 41144.746 | 0 | 0 |
| PTGIS | Q16647 | 0 | 195333.69 | 284999.418 | 248207 | 0 |
| PTGR1 | Q14914 | 451133.06 | 567889.88 | 496488.67 | 513819.926 | 0 |
| PTGR2 | Q8N8N7 | 0 | 0 | 0 | 0 | 0 |
| PTK2 | Q05397-5 | 0 | 127315.8 | 0 | 114806.87 | 0 |
| PTK2 | Q05397-2 | 0 | 0 | 0 | 0 | 0 |
| PTK7 | Q13308-6 | 0 | 203150.39 | 412579.22 | 305007.72 | 0 |

| Gene | ID | s1_11 | s1_12 | s1_13 | s1_14 | s1_15 |
|---|---|---|---|---|---|---|
| PTK7 | Q13308-4 | 0 | 33426.273 | 83690.853 | 33900.973 | 0 |
| PTMA | P06454-2 | 5719929.03 | 3031149.94 | 4997551.75 | 2688973.76 | 0 |
| PTMS | P20962 | 0 | 0 | 0 | 0 | 0 |
| PTN | P21246 | 0 | 0 | 0 | 0 | 0 |
| PTP4A2 | Q12974-3 | 0 | 0 | 0 | 0 | 0 |
| PTPA | Q15257-2 | 0 | 130745.805 | 0 | 108657.12 | 0 |
| PTPN1 | P18031 | 0 | 0 | 0 | 0 | 0 |
| PTPN11 | Q06124-1 | 0 | 129791.664 | 0 | 117458.055 | 0 |
| PTPN12 | Q05209 | 0 | 99016.02 | 0 | 74023.445 | 0 |
| PTPN12 | Q05209-2 | 0 | 0 | 0 | 0 | 0 |
| PTPN21 | Q16825 | 0 | 0 | 0 | 0 | 0 |
| PTPN23 | Q9H3S7 | 0 | 32196.193 | 0 | 0 | 0 |
| PTPN6 | P29350-2 | 0 | 0 | 0 | 0 | 0 |
| PTPN6 | P29350-3 | 0 | 0 | 0 | 0 | 0 |
| PTPN9 | P43378 | 0 | 0 | 0 | 0 | 0 |
| PTPRA | P18433-6 | 0 | 51809.74 | 0 | 0 | 0 |
| PTPRD | P23468-2 | 0 | 70557.51 | 6674.687 | 95396.516 | 0 |
| PTPRF | P10586-2 | 0 | 75058.22 | 0 | 76468.67 | 0 |
| PTPRS | Q13332-2 | 0 | 94244.36 | 0 | 77365.01 | 0 |
| PTRH2 | Q9Y3E5 | 0 | 24238.621 | 0 | 0 | 0 |
| PTRHD1 | Q6GMV3 | 0 | 83548.54 | 0 | 0 | 0 |
| PTX3 | P26022 | 0 | 106983.172 | 345573.904 | 251267.419 | 0 |
| PUDP | Q08623 | 276498.47 | 151319.28 | 0 | 118539.55 | 0 |
| PUDP | Q08623-2 | 0 | 0 | 0 | 0 | 0 |
| PUF60 | Q9UHX1-2 | 1123956.92 | 869293.887 | 1064601.385 | 1014305.15 | 0 |
| PUF60 | Q9UHX1-6 | 1150837.55 | 773936.36 | 1093250.445 | 897442.01 | 0 |
| PUM1 | Q14671-2 | 0 | 0 | 0 | 0 | 0 |
| PUM1 | Q14671-4 | 0 | 0 | 0 | 0 | 0 |
| PUM2 | Q8TB72-2 | 0 | 0 | 0 | 0 | 0 |
| PUM3 | Q15397 | 0 | 81845.98 | 0 | 79628.31 | 0 |
| PURA | Q00577 | 0 | 128501.676 | 26996.152 | 113853.06 | 0 |
| PURB | Q96QR8 | 0 | 491542.335 | 80816.27 | 361658.3 | 0 |
| PUS7 | Q96PZ0-2 | 0 | 0 | 0 | 0 | 0 |
| PVALB | P20472 | 0 | 0 | 0 | 0 | 0 |
| PWP1 | Q13610 | 0 | 115753.36 | 0 | 0 | 0 |
| PWP2 | Q15269 | 0 | 225583.97 | 0 | 249743.81 | 0 |
| PWWP3A | Q2TAK8-3 | 0 | 0 | 0 | 0 | 0 |
| PXDN | Q92626 | 0 | 140820 | 70458.168 | 222878.495 | 0 |
| PXN | P49023-2 | 0 | 0 | 0 | 0 | 0 |
| PYCARD | Q9ULZ3-2 | 0 | 0 | 0 | 0 | 0 |
| PYCR1 | P32322 | 0 | 63281.156 | 313018.47 | 113258.12 | 0 |
| PYCR1 | P32322-2 | 0 | 38220.824 | 42848.613 | 63604.234 | 0 |
| PYCR1 | P32322-3 | 0 | 38220.824 | 80626.301 | 88112.189 | 0 |

| Gene | ID | s1_11 | s1_12 | s1_13 | s1_14 | s1_15 |
|---|---|---|---|---|---|---|
| PYCR2 | Q96C36 | 0 | 139968.941 | 46565.56 | 133569.84 | 0 |
| PYCR3 | Q53H96-2 | 0 | 0 | 0 | 0 | 0 |
| PYGB | P11216 | 557787.634 | 467729.585 | 926231.616 | 397803.83 | 967797.75 |
| PYGL | P06737-2 | 317045.6 | 268567.847 | 546188.05 | 219423.97 | 622918.2 |
| PYGM | P11217 | 1118341.75 | 298422.05 | 1112337.1 | 453427.556 | 1719664.29 |
| PYGO2 | Q9BRQ0 | 0 | 0 | 0 | 0 | 0 |
| PYM1 | Q9BRP8-2 | 0 | 0 | 0 | 0 | 0 |
| PZP | P20742 | 0 | 0 | 0 | 0 | 0 |
| QARS1 | P47897 | 179705.16 | 113539.88 | 110254.08 | 120758.04 | 0 |
| QARS1 | P47897-2 | 0 | 0 | 0 | 0 | 0 |
| QDPR | P09417 | 311953.56 | 80535.91 | 342858.66 | 110996.34 | 0 |
| QKI | Q96PU8-6 | 359820.47 | 232404.3 | 382291.89 | 246524.906 | 0 |
| QKI | Q96PU8-3 | 0 | 0 | 0 | 0 | 0 |
| QPRT | Q15274 | 0 | 0 | 0 | 0 | 0 |
| QRICH1 | Q2TAL8 | 0 | 28210.12 | 0 | 0 | 0 |
| QRSL1 | Q9H0R6-2 | 0 | 0 | 0 | 0 | 0 |
| QSER1 | Q2KHR3-2 | 0 | 0 | 0 | 0 | 0 |
| QSOX1 | O00391-2 | 0 | 0 | 0 | 0 | 0 |
| QSOX2 | Q6ZRP7 | 0 | 0 | 0 | 0 | 0 |
| QTRT1 | Q9BXR0-2 | 0 | 0 | 0 | 0 | 0 |
| QTRT2 | Q9H974-2 | 0 | 0 | 0 | 0 | 0 |
| RAB10 | P61026 | 390351.38 | 403530.53 | 0 | 515987.97 | 0 |
| RAB11A | P62491 | 390496.9 | 273210.6 | 537122.94 | 350196.2 | 0 |
| RAB11B | Q15907 | 535683.56 | 897824.6 | 889608.8 | 970196.2 | 0 |
| RAB11B | Q15907-2 | 0 | 59215.18 | 80740.94 | 21919.207 | 0 |
| RAB11FIP5 | Q9BXF6 | 0 | 0 | 0 | 0 | 0 |
| RAB12 | Q6IQ22 | 0 | 0 | 0 | 0 | 0 |
| RAB13 | P51153 | 0 | 205632 | 0 | 0 | 0 |
| RAB14 | P61106 | 0 | 86376.766 | 545751.94 | 127862.45 | 0 |
| RAB18 | Q9NP72 | 0 | 309078.12 | 0 | 0 | 0 |
| RAB18 | Q9NP72-2 | 0 | 0 | 0 | 0 | 0 |
| RAB1A | P62820 | 576670.9 | 973988.44 | 1363769.91 | 1492981.52 | 0 |
| RAB1B | Q9H0U4 | 503646.9 | 872936.25 | 879963.305 | 1245223.375 | 0 |
| RAB1C | Q92928 | 970832.4 | 498996.22 | 2201044 | 1021352.25 | 0 |
| RAB21 | Q9UL25 | 0 | 187644.84 | 0 | 147458.2 | 0 |
| RAB22A | Q9UL26 | 0 | 0 | 0 | 0 | 0 |
| RAB23 | Q9ULC3 | 0 | 0 | 0 | 0 | 0 |
| RAB24 | Q969Q5 | 0 | 0 | 0 | 0 | 0 |
| RAB2A | P61019 | 0 | 405294.28 | 410103 | 399440.84 | 0 |
| RAB2B | Q8WUD1 | 0 | 372773.12 | 318386.9 | 365058.7 | 0 |
| RAB31 | Q13636 | 0 | 0 | 0 | 0 | 0 |
| RAB32 | Q13637 | 0 | 93932.77 | 0 | 100460.45 | 0 |
| RAB34 | Q9BZG1 | 0 | 199208.12 | 519047.85 | 246497.84 | 0 |

| Gene | ID | s1_11 | s1_12 | s1_13 | s1_14 | s1_15 |
|---|---|---|---|---|---|---|
| RAB34 | P0DI83 | 0 | 0 | 0 | 0 | 0 |
| RAB35 | Q15286 | 0 | 436495.16 | 2050156.4 | 1140219.2 | 0 |
| RAB3A | P20336 | 0 | 0 | 0 | 0 | 0 |
| RAB3B | P20337 | 0 | 0 | 0 | 0 | 0 |
| RAB3D | O95716 | 0 | 0 | 0 | 214218.89 | 0 |
| RAB3GAP1 | Q15042-4 | 0 | 0 | 0 | 0 | 0 |
| RAB3GAP2 | Q9H2M9 | 0 | 70017.375 | 0 | 67688.28 | 0 |
| RAB3IL1 | Q8TBN0-2 | 0 | 0 | 0 | 0 | 0 |
| RAB43 | Q86YS6 | 0 | 0 | 0 | 0 | 0 |
| RAB4A | P20338 | 0 | 0 | 0 | 0 | 0 |
| RAB5A | P20339 | 192120.3 | 340905.5 | 235919.38 | 277839.47 | 0 |
| RAB5A | P20339-2 | 0 | 0 | 0 | 0 | 0 |
| RAB5B | P61020 | 224571.86 | 260996.97 | 259850.84 | 281041.66 | 0 |
| RAB5B | P61020-2 | 0 | 0 | 0 | 0 | 0 |
| RAB5C | P51148-2 | 366209.97 | 586316.5 | 466228.103 | 756669.42 | 0 |
| RAB6A | P20340 | 0 | 209306.55 | 0 | 0 | 0 |
| RAB6A | P20340-2 | 0 | 342289.8 | 330838.84 | 367284.8 | 0 |
| RAB7A | P51149 | 530180.56 | 212410.73 | 707890.066 | 263885.297 | 0 |
| RAB8A | P61006 | 0 | 129646.48 | 754233.06 | 283095.7 | 0 |
| RAB8B | Q92930 | 0 | 124324.266 | 0 | 0 | 0 |
| RAB9A | P51151 | 0 | 0 | 0 | 83834.164 | 0 |
| RAB9B | Q9NP90 | 0 | 0 | 0 | 0 | 0 |
| RABEP1 | Q15276-2 | 203889.34 | 108042.875 | 308653.88 | 170740.81 | 0 |
| RABEP2 | Q9H5N1-2 | 0 | 0 | 0 | 0 | 0 |
| RABGAP1 | Q9Y3P9 | 0 | 0 | 0 | 0 | 0 |
| RABGAP1 | Q9Y3P9-3 | 0 | 0 | 0 | 0 | 0 |
| RABGAP1L | Q5R372-2 | 0 | 0 | 0 | 0 | 0 |
| RABGGTA | Q92696 | 0 | 0 | 0 | 0 | 0 |
| RABIF | P47224 | 0 | 0 | 0 | 0 | 0 |
| RABL2A | Q9UBK7-2 | 0 | 0 | 0 | 81073.445 | 0 |
| RABL3 | Q5HYI8 | 32837.234 | 39490.105 | 52311.035 | 74161.234 | 0 |
| RABL6 | Q3YEC7-2 | 0 | 0 | 0 | 0 | 0 |
| RABL6 | Q3YEC7 | 0 | 0 | 0 | 0 | 0 |
| RAC1 | P63000-2 | 0 | 0 | 0 | 0 | 0 |
| RACK1 | P63244 | 971143.98 | 897890.775 | 1290779.2 | 964730.316 | 0 |
| RAD1 | O60671-2 | 0 | 0 | 0 | 0 | 0 |
| RAD21 | O60216 | 0 | 256566.74 | 245639.614 | 204177.05 | 0 |
| RAD23A | P54725 | 0 | 254333.94 | 0 | 246706.3 | 0 |
| RAD23A | P54725-3 | 0 | 247889.3 | 0 | 292400.25 | 0 |
| RAD23A | P54725-2 | 0 | 0 | 0 | 0 | 0 |
| RAD23B | P54727 | 1146540.2 | 976904.555 | 804451.49 | 966168.75 | 0 |
| RAD23B | P54727-2 | 0 | 0 | 0 | 0 | 0 |
| RAD50 | Q92878-2 | 0 | 143885.67 | 0 | 142451.53 | 0 |

| Gene | ID | s1_11 | s1_12 | s1_13 | s1_14 | s1_15 |
|---|---|---|---|---|---|---|
| RAE1 | P78406 | 524621.69 | 165841.863 | 86443.6 | 274611.92 | 0 |
| RAF1 | P04049-2 | 0 | 32056.033 | 39328.508 | 0 | 0 |
| RAI1 | Q7Z5J4-2 | 0 | 0 | 0 | 0 | 0 |
| RAI14 | Q9P0K7-2 | 256740.83 | 145247.008 | 340282.875 | 208815.857 | 0 |
| RALA | P11233 | 0 | 121922.92 | 0 | 107156.01 | 0 |
| RALB | P11234-2 | 0 | 118938.91 | 0 | 104533.41 | 0 |
| RALGAPA1 | Q6GYQ0-2 | 0 | 0 | 0 | 0 | 0 |
| RALGAPB | Q86X10-2 | 0 | 0 | 0 | 0 | 0 |
| RALGAPB | Q86X10-3 | 0 | 0 | 0 | 0 | 0 |
| RALY | Q9UKM9 | 458424.7 | 390044.83 | 597031.009 | 404009.28 | 0 |
| RAN | P62826 | 2996510 | 2219218.3 | 3872337.55 | 2732944.66 | 0 |
| RANBP1 | P43487-2 | 339408.22 | 0 | 0 | 0 | 0 |
| RANBP2 | P49792 | 0 | 171563.66 | 329365.802 | 233642.677 | 0 |
| RANBP3 | Q9H6Z4-2 | 0 | 90168.37 | 193006.34 | 94707.16 | 0 |
| RANBP6 | O60518 | 0 | 191574.69 | 0 | 0 | 0 |
| RANBP9 | Q96S59-2 | 0 | 0 | 0 | 0 | 0 |
| RANGAP1 | P46060 | 0 | 220198.756 | 43216.582 | 175157.45 | 0 |
| RAP1A | P62834 | 203624.5 | 617493.25 | 413753.47 | 679285.44 | 0 |
| RAP1B | P61224 | 203624.5 | 637368.5 | 413753.47 | 676905.9 | 0 |
| RAP1B | P61224-2 | 0 | 0 | 0 | 0 | 0 |
| RAP1GDS1 | P52306-5 | 0 | 98249.08 | 268410.53 | 101955.02 | 0 |
| RAP2A | P10114 | 0 | 0 | 0 | 0 | 0 |
| RAP2B | P61225 | 0 | 123463.2 | 0 | 162821.72 | 0 |
| RAP2C | Q9Y3L5 | 0 | 119128.26 | 0 | 153370.83 | 0 |
| RAPH1 | Q70E73 | 0 | 0 | 0 | 0 | 0 |
| RARG | P13631-2 | 0 | 0 | 0 | 0 | 0 |
| RARS1 | P54136 | 367097.06 | 295645 | 603726.923 | 360019.098 | 0 |
| RARS1 | P54136-2 | 0 | 0 | 0 | 0 | 0 |
| RASA1 | P20936 | 0 | 0 | 0 | 0 | 0 |
| RASA1 | P20936-2 | 0 | 0 | 0 | 0 | 0 |
| RASA2 | Q15283-2 | 0 | 0 | 0 | 0 | 0 |
| RASA4B | C9J798 | 0 | 0 | 0 | 0 | 0 |
| RASSF4 | Q9H2L5-4 | 0 | 0 | 0 | 0 | 0 |
| RAVER1 | Q8IY67-2 | 68147.266 | 234071.835 | 61244.527 | 309882.09 | 0 |
| RAVER2 | Q9HCJ3-2 | 0 | 0 | 0 | 0 | 0 |
| RAX2 | Q96IS3 | 0 | 0 | 0 | 0 | 0 |
| RBBP4 | Q09028-3 | 1058939.9 | 256583.362 | 724346.077 | 210506.42 | 0 |
| RBBP5 | Q15291 | 0 | 300897.75 | 0 | 188843.45 | 0 |
| RBBP5 | Q15291-2 | 0 | 0 | 0 | 0 | 0 |
| RBBP6 | Q7Z6E9-2 | 0 | 0 | 0 | 0 | 0 |
| RBBP7 | Q16576 | 483693.12 | 23782.395 | 368738.28 | 130657.85 | 0 |
| RBBP7 | Q16576-2 | 0 | 61320.72 | 47006.293 | 0 | 0 |
| RBBP9 | O75884 | 0 | 0 | 0 | 0 | 0 |

| Gene | ID | s1_11 | s1_12 | s1_13 | s1_14 | s1_15 |
|---|---|---|---|---|---|---|
| RBFOX2 | O43251-6 | 1994969.38 | 435561.5 | 227613.45 | 692619.11 | 0 |
| RBKS | Q9H477 | 0 | 0 | 0 | 0 | 0 |
| RBM10 | P98175-2 | 80385.19 | 161545.3 | 49617.863 | 91495.48 | 0 |
| RBM12 | Q9NTZ6 | 46562.676 | 163281.294 | 108541.742 | 104561.62 | 0 |
| RBM12B | Q8IXT5 | 96267.78 | 60899.55 | 75970.068 | 188416.265 | 0 |
| RBM14 | Q96PK6 | 173284.55 | 398148.594 | 318930.2 | 343235.227 | 0 |
| RBM14 | Q96PK6-5 | 93015.21 | 201797.516 | 165900.95 | 144652.946 | 0 |
| RBM15 | Q96T37-2 | 51929.586 | 138408.105 | 43794.367 | 91209.6 | 0 |
| RBM15B | Q8NDT2 | 60162.266 | 168010.05 | 34431.32 | 40458.785 | 0 |
| RBM17 | Q96I25 | 72352.67 | 109114.184 | 0 | 73756.21 | 0 |
| RBM19 | Q9Y4C8 | 0 | 0 | 0 | 0 | 0 |
| RBM22 | Q9NW64 | 230596.77 | 540693.14 | 165090.83 | 435072.555 | 0 |
| RBM22 | Q9NW64-2 | 0 | 0 | 0 | 0 | 0 |
| RBM25 | P49756 | 104114.61 | 152168.786 | 0 | 266828.104 | 0 |
| RBM25 | P49756-2 | 0 | 0 | 0 | 0 | 0 |
| RBM26 | Q5T8P6 | 0 | 0 | 0 | 0 | 0 |
| RBM26 | Q5T8P6-2 | 0 | 50474.047 | 0 | 0 | 0 |
| RBM26 | Q5T8P6-3 | 0 | 50474.047 | 0 | 0 | 0 |
| RBM27 | Q9P2N5 | 0 | 0 | 0 | 0 | 0 |
| RBM28 | Q9NW13-2 | 0 | 0 | 0 | 0 | 0 |
| RBM28 | Q9NW13 | 0 | 0 | 0 | 0 | 0 |
| RBM3 | P98179 | 2271210.284 | 534712.62 | 907527.94 | 670739.02 | 0 |
| RBM33 | Q96EV2 | 0 | 0 | 0 | 0 | 0 |
| RBM34 | P42696 | 0 | 59843.434 | 0 | 0 | 0 |
| RBM39 | Q14498-2 | 130042.44 | 534069.48 | 439760.005 | 427534.511 | 0 |
| RBM4 | Q9BWF3 | 53911.668 | 368173.97 | 69345.88 | 336489.716 | 0 |
| RBM42 | Q9BTD8-2 | 81217.45 | 67044.09 | 68422.914 | 81895.41 | 0 |
| RBM45 | Q8IUH3-3 | 0 | 0 | 0 | 0 | 0 |
| RBM4B | Q9BQ04 | 69885.62 | 124262.197 | 107126.258 | 87697.945 | 0 |
| RBM5 | P52756 | 0 | 0 | 0 | 0 | 0 |
| RBM6 | P78332 | 0 | 0 | 0 | 0 | 0 |
| RBM7 | Q9Y580 | 0 | 0 | 0 | 0 | 0 |
| RBM8A | Q9Y5S9-2 | 1770189.04 | 1000454.81 | 1102846.14 | 850201.142 | 0 |
| RBMS1 | P29558-2 | 0 | 0 | 0 | 0 | 0 |
| RBMS2 | Q15434 | 0 | 0 | 0 | 0 | 0 |
| RBMS3 | Q6XE24-3 | 0 | 0 | 0 | 0 | 0 |
| RBMX | P38159 | 354625.34 | 691704.3 | 851527.85 | 397951.4 | 0 |
| RBMX2 | Q9Y388 | 0 | 0 | 0 | 0 | 0 |
| RBP1 | P09455 | 1092371.5 | 364235.97 | 796106.05 | 605682.7 | 0 |
| RBP1 | P09455-2 | 0 | 0 | 0 | 0 | 0 |
| RBP4 | P02753 | 0 | 0 | 0 | 0 | 0 |
| RBPJ | Q06330-2 | 0 | 0 | 0 | 0 | 0 |
| RBPJ | Q06330 | 0 | 0 | 0 | 0 | 0 |

| Gene | ID | s1_11 | s1_12 | s1_13 | s1_14 | s1_15 |
|---|---|---|---|---|---|---|
| RBPMS | Q93062-3 | 0 | 0 | 0 | 0 | 0 |
| RBSN | Q9H1K0 | 0 | 0 | 0 | 0 | 0 |
| RBX1 | P62877 | 0 | 0 | 0 | 0 | 0 |
| RCC1 | P18754-2 | 450600.6 | 233641.27 | 509797.324 | 302301.45 | 0 |
| RCC2 | Q9P258 | 1127893.52 | 791896.01 | 993406.72 | 639803.94 | 0 |
| RCL1 | Q9Y2P8 | 0 | 0 | 0 | 0 | 0 |
| RCN1 | Q15293 | 1207789.8 | 271091.16 | 879996.94 | 295850.94 | 0 |
| RCN1 | Q15293-2 | 0 | 0 | 0 | 0 | 0 |
| RCN2 | Q14257-2 | 3606370.7 | 1680086.093 | 1743289.704 | 2406712.38 | 0 |
| RCN3 | Q96D15 | 253308.64 | 0 | 538493.94 | 0 | 0 |
| RCOR1 | Q9UKL0 | 42932.613 | 177404.08 | 183421.193 | 125789.93 | 0 |
| RCOR2 | Q8IZ40 | 47954.324 | 169368.815 | 39245.23 | 93039.57 | 0 |
| RCOR3 | Q9P2K3-2 | 0 | 157659.641 | 263067.677 | 105088.97 | 0 |
| RCSD1 | Q6JBY9 | 0 | 0 | 0 | 0 | 0 |
| RDH11 | Q8TC12-2 | 0 | 0 | 0 | 0 | 0 |
| RDH13 | Q8NBN7 | 0 | 0 | 0 | 0 | 0 |
| RDH13 | Q8NBN7-2 | 0 | 0 | 0 | 0 | 0 |
| RDH14 | Q9HBH5 | 0 | 0 | 0 | 0 | 0 |
| RDX | P35241-5 | 968086.208 | 756908.13 | 753387.64 | 681741.335 | 0 |
| REC8 | O95072-2 | 0 | 0 | 0 | 0 | 0 |
| RECK | O95980 | 0 | 0 | 0 | 0 | 0 |
| RECQL | P46063 | 0 | 73243.13 | 177397.89 | 54396.355 | 0 |
| REEP5 | Q00765 | 0 | 0 | 0 | 0 | 0 |
| RELA | Q04206-2 | 0 | 0 | 0 | 0 | 0 |
| RELCH | Q9P260-2 | 0 | 0 | 0 | 0 | 0 |
| RELL1 | Q8IUW5 | 0 | 0 | 0 | 0 | 0 |
| REPIN1 | Q9BWE0-4 | 0 | 0 | 0 | 0 | 0 |
| REPS1 | Q96D71-2 | 0 | 27359.562 | 0 | 0 | 0 |
| REPS2 | Q8NFH8-3 | 0 | 0 | 0 | 0 | 0 |
| RER1 | O15258 | 0 | 0 | 90396.34 | 0 | 0 |
| RERE | Q9P2R6 | 0 | 0 | 0 | 0 | 0 |
| RETN | Q9HD89 | 0 | 0 | 0 | 0 | 0 |
| RETREG3 | Q86VR2 | 0 | 0 | 0 | 0 | 0 |
| REV1 | Q9UBZ9-2 | 0 | 0 | 0 | 0 | 0 |
| REXO2 | Q9Y3B8-2 | 0 | 0 | 0 | 0 | 0 |
| RFC1 | P35251-2 | 42350.383 | 143952.254 | 215959.31 | 105553.01 | 0 |
| RFC2 | P35250 | 0 | 161182.38 | 120857.23 | 132058.17 | 0 |
| RFC3 | P40938 | 0 | 84520.945 | 0 | 0 | 0 |
| RFC3 | P40938-2 | 0 | 0 | 0 | 0 | 0 |
| RFC4 | P35249 | 221490.42 | 217940.185 | 46606.39 | 186757.1 | 0 |
| RFC5 | P40937-2 | 0 | 114064.2 | 84112.88 | 128791.055 | 0 |
| RFLNA | Q6ZTI6-2 | 0 | 0 | 0 | 0 | 0 |
| RFLNA | Q6ZTI6 | 0 | 58076.934 | 70332.664 | 0 | 0 |

| Gene | ID | s1_11 | s1_12 | s1_13 | s1_14 | s1_15 |
|---|---|---|---|---|---|---|
| RFTN1 | Q14699 | 0 | 0 | 0 | 0 | 0 |
| RFTN2 | Q52LD8 | 0 | 0 | 0 | 0 | 0 |
| RFX1 | P22670 | 0 | 0 | 0 | 0 | 0 |
| RFX2 | P48378-2 | 0 | 0 | 0 | 0 | 0 |
| RFX3 | P48380-2 | 0 | 0 | 0 | 0 | 0 |
| RGN | Q15493 | 0 | 0 | 0 | 0 | 0 |
| RGS10 | O43665-1 | 0 | 0 | 0 | 0 | 0 |
| RHAG | Q02094 | 0 | 0 | 0 | 0 | 0 |
| RHBDD2 | Q6NTF9-2 | 0 | 0 | 0 | 0 | 0 |
| RHBDD3 | Q9Y3P4 | 0 | 0 | 0 | 0 | 0 |
| RHCE | P18577-10 | 0 | 0 | 0 | 0 | 0 |
| RHEB | Q15382 | 0 | 0 | 0 | 0 | 0 |
| RHOA | P61586 | 0 | 262898.66 | 241307.83 | 225813.97 | 0 |
| RHOB | P62745 | 0 | 221799.86 | 0 | 166333.66 | 0 |
| RHOC | P08134 | 0 | 257790.02 | 301658.494 | 227646.379 | 0 |
| RHOG | P84095 | 0 | 0 | 0 | 0 | 0 |
| RHOJ | Q9H4E5-2 | 0 | 0 | 0 | 0 | 0 |
| RHOT1 | Q8IXI2-2 | 0 | 0 | 0 | 0 | 0 |
| RHOT2 | Q8IXI1 | 0 | 0 | 30178.99 | 28621.207 | 0 |
| RHOT2 | Q8IXI1-2 | 0 | 0 | 0 | 0 | 0 |
| RIC8A | Q9NPQ8-3 | 0 | 112051.72 | 149331.732 | 142670.431 | 0 |
| RIC8A | Q9NPQ8-4 | 0 | 112757.92 | 124527.305 | 127441.59 | 0 |
| RICTOR | Q6R327-3 | 0 | 0 | 0 | 0 | 0 |
| RIDA | P52758 | 0 | 256405.9 | 0 | 207699.73 | 0 |
| RIF1 | Q5UIP0-2 | 0 | 133757.88 | 0 | 166036.73 | 0 |
| RILP | Q96NA2 | 0 | 0 | 0 | 0 | 0 |
| RILPL1 | Q5EBL4-2 | 0 | 77147.984 | 0 | 85987.836 | 0 |
| RIMS2 | Q9UQ26-1 | 0 | 0 | 0 | 0 | 0 |
| RING1 | Q06587-2 | 0 | 0 | 0 | 0 | 0 |
| RING1 | Q06587 | 0 | 0 | 0 | 0 | 0 |
| RINT1 | Q6NUQ1 | 0 | 0 | 0 | 0 | 0 |
| RIOK1 | Q9BRS2 | 0 | 0 | 0 | 0 | 0 |
| RIOK2 | Q9BVS4-2 | 0 | 0 | 0 | 0 | 0 |
| RIOX1 | Q9H6W3 | 0 | 46907.742 | 45491.953 | 0 | 0 |
| RIOX2 | Q8IUF8-2 | 0 | 0 | 0 | 0 | 0 |
| RIPK1 | Q13546 | 0 | 0 | 0 | 0 | 0 |
| RIPK1 | Q13546-2 | 0 | 0 | 0 | 0 | 0 |
| RIPOR1 | Q6ZS17-2 | 0 | 0 | 0 | 0 | 0 |
| RMDN1 | Q96DB5 | 0 | 0 | 0 | 89643.57 | 0 |
| RMDN3 | Q96TC7-2 | 0 | 0 | 39629.67 | 0 | 0 |
| RNASE1 | P07998 | 0 | 0 | 0 | 0 | 0 |
| RNASE3 | P12724 | 0 | 0 | 0 | 0 | 0 |
| RNASEH2A | O75792 | 0 | 0 | 0 | 0 | 0 |

| Gene | ID | s1_11 | s1_12 | s1_13 | s1_14 | s1_15 |
|---|---|---|---|---|---|---|
| RNASEH2C | Q8TDP1 | 0 | 0 | 0 | 0 | 0 |
| RNF114 | Q9Y508-2 | 0 | 0 | 0 | 0 | 0 |
| RNF121 | Q9H920 | 0 | 0 | 0 | 0 | 0 |
| RNF123 | Q5XPI4-2 | 0 | 0 | 0 | 0 | 0 |
| RNF2 | Q99496 | 38713.26 | 79885.36 | 223873.11 | 27811.352 | 0 |
| RNF20 | Q5VTR2 | 213438.574 | 123689.496 | 46864.957 | 88652.83 | 0 |
| RNF213 | Q63HN8-4 | 0 | 0 | 0 | 0 | 0 |
| RNF214 | Q8ND24 | 0 | 199875.48 | 0 | 253685.75 | 0 |
| RNF220 | Q5VTB9-3 | 0 | 0 | 0 | 0 | 0 |
| RNF227 | A6NIN4 | 0 | 0 | 0 | 0 | 0 |
| RNF25 | Q96BH1 | 0 | 0 | 0 | 0 | 0 |
| RNF39 | Q9H2S5 | 0 | 0 | 0 | 0 | 0 |
| RNF40 | O75150-3 | 195930.34 | 65163.27 | 0 | 79160.11 | 0 |
| RNF40 | O75150 | 32173.47 | 43053.13 | 56030.37 | 0 | 0 |
| RNF41 | Q9H4P4-2 | 0 | 0 | 0 | 0 | 0 |
| RNF5 | Q99942 | 0 | 0 | 0 | 0 | 0 |
| RNF7 | Q9UBF6 | 0 | 0 | 0 | 0 | 0 |
| RNF7 | Q9UBF6-4 | 0 | 0 | 0 | 0 | 0 |
| RNGTT | O60942-2 | 0 | 0 | 0 | 0 | 0 |
| RNH1 | P13489 | 100597.11 | 300320.57 | 376064.042 | 295287.895 | 0 |
| RNMT | O43148-2 | 236891.834 | 230724.87 | 39114.89 | 646327.35 | 0 |
| RNPEP | Q9H4A4 | 0 | 237210.12 | 181906.67 | 280967.25 | 0 |
| RNPS1 | Q15287-2 | 60347.08 | 124941.098 | 203270.15 | 92666.42 | 0 |
| RO60 | P10155 | 0 | 341225.92 | 380666.54 | 266246.625 | 0 |
| RO60 | P10155-3 | 0 | 0 | 21354.908 | 38799.477 | 0 |
| ROBO1 | Q9Y6N7-2 | 197905.25 | 98416.54 | 0 | 104638.58 | 0 |
| ROBO2 | Q9HCK4-2 | 0 | 0 | 0 | 0 | 0 |
| ROCK1 | Q13464 | 0 | 118596.336 | 0 | 106000.586 | 0 |
| ROCK2 | O75116 | 0 | 139508.221 | 0 | 109856.83 | 0 |
| ROMO1 | P60602-2 | 0 | 0 | 0 | 0 | 0 |
| ROR1 | Q01973 | 0 | 0 | 0 | 0 | 0 |
| RP2 | O75695 | 0 | 0 | 0 | 0 | 0 |
| RPA1 | P27694 | 707386.832 | 802741.245 | 672256.59 | 794841.29 | 0 |
| RPA2 | P15927-2 | 496473.925 | 488555.13 | 273057.44 | 399724.88 | 0 |
| RPA3 | P35244 | 595032.44 | 335338.53 | 545059.46 | 326822.9 | 0 |
| RPAP3 | Q9H6T3-2 | 0 | 124767.62 | 0 | 98886.695 | 0 |
| RPE | Q96AT9 | 0 | 211548.3 | 0 | 190134.69 | 0 |
| RPE | Q96AT9-2 | 0 | 0 | 44703.59 | 39098.09 | 0 |
| RPF1 | Q9H9Y2 | 0 | 0 | 0 | 0 | 0 |
| RPF2 | Q9H7B2 | 0 | 94177.13 | 0 | 0 | 0 |
| RPGR | Q92834-2 | 0 | 0 | 0 | 0 | 0 |
| RPIA | P49247 | 0 | 0 | 0 | 0 | 0 |
| RPL10 | P27635 | 130305.945 | 474136.37 | 1363039.57 | 516750.205 | 0 |

| Gene | ID | s1_11 | s1_12 | s1_13 | s1_14 | s1_15 |
|---|---|---|---|---|---|---|
| RPL10A | P62906 | 0 | 71901.41 | 535273.7 | 44709.477 | 0 |
| RPL11 | P62913 | 63905.242 | 438071.93 | 987366.82 | 282873.07 | 0 |
| RPL12 | P30050 | 1633509.27 | 811715.2 | 3168578.924 | 949468.43 | 0 |
| RPL13 | P26373 | 0 | 250320.611 | 217241.169 | 44552.664 | 0 |
| RPL13A | P40429 | 221229.72 | 1126913.4 | 1719043.58 | 1377198.77 | 0 |
| RPL14 | P50914 | 1234997.39 | 1259993.56 | 1881055.8 | 1218572 | 0 |
| RPL15 | P61313 | 260636.34 | 308905.65 | 222655.437 | 601497.15 | 0 |
| RPL17 | P18621-3 | 2324613.87 | 1715834.086 | 1670032.13 | 2259160.42 | 0 |
| RPL18 | Q07020-2 | 360953.38 | 625974.4 | 1441162.73 | 692725.31 | 0 |
| RPL18A | Q02543 | 131641.89 | 150199.81 | 204121.556 | 140554.17 | 0 |
| RPL19 | P84098 | 0 | 146707.72 | 83008.375 | 96485.8 | 0 |
| RPL21 | P46778 | 775742.77 | 523323.08 | 884777.431 | 726417.28 | 0 |
| RPL22 | P35268 | 54647.492 | 1065502.35 | 590176.485 | 885942.8 | 0 |
| RPL23 | P62829 | 1782210.4 | 1163076.07 | 1988565.72 | 2006659.52 | 0 |
| RPL23A | P62750 | 78281.73 | 457083.145 | 394049.034 | 544505.1 | 0 |
| RPL24 | P83731 | 0 | 138832.12 | 118235.82 | 0 | 0 |
| RPL26 | P61254 | 0 | 0 | 0 | 0 | 0 |
| RPL27 | P61353 | 65535.67 | 0 | 294473.72 | 0 | 0 |
| RPL27A | P46776 | 0 | 118859.7 | 119737.58 | 0 | 0 |
| RPL28 | P46779-2 | 91835.18 | 43437.6 | 52238.766 | 0 | 0 |
| RPL29 | P47914 | 0 | 0 | 0 | 0 | 0 |
| RPL3 | P39023 | 1579375.3 | 2087653.484 | 1969755.615 | 2452852.03 | 0 |
| RPL30 | P62888 | 0 | 363578.81 | 50034.344 | 298506.22 | 0 |
| RPL31 | P62899 | 873200.06 | 297915.8 | 902565.3 | 364880.47 | 0 |
| RPL31 | P62899-2 | 88374.11 | 40991.664 | 45416.027 | 0 | 0 |
| RPL32 | P62910 | 0 | 113571.311 | 65923.8 | 0 | 0 |
| RPL34 | P49207 | 0 | 209842.19 | 121912.266 | 0 | 0 |
| RPL35 | P42766 | 415090.386 | 346761.37 | 959209.168 | 433843.52 | 0 |
| RPL35A | P18077 | 0 | 0 | 0 | 0 | 0 |
| RPL36 | Q9Y3U8 | 0 | 48928.117 | 33267.004 | 0 | 0 |
| RPL36A | P83881 | 0 | 0 | 0 | 0 | 0 |
| RPL37A | P61513 | 159565.06 | 78897.46 | 0 | 190266.27 | 0 |
| RPL38 | P63173 | 0 | 46414.062 | 52535.203 | 120692.652 | 0 |
| RPL39P5 | Q59GN2 | 0 | 0 | 0 | 0 | 0 |
| RPL3L | Q92901 | 0 | 0 | 0 | 0 | 0 |
| RPL4 | P36578 | 1314868.76 | 685321.83 | 1787556.74 | 1160943.91 | 0 |
| RPL5 | P46777 | 287729.31 | 1070016.408 | 950591.04 | 1167761.86 | 0 |
| RPL6 | Q02878 | 1093025.74 | 1132751.57 | 1023496.99 | 1528380.386 | 0 |
| RPL7 | P18124 | 66996.6 | 460137.06 | 259821.26 | 251530.2 | 0 |
| RPL7A | P62424 | 272284.03 | 448822.296 | 1207543.674 | 720983.23 | 0 |
| RPL7L1 | Q6DKI1 | 0 | 0 | 0 | 0 | 0 |
| RPL8 | P62917 | 445654.8 | 505164.874 | 558827.19 | 621839.81 | 0 |
| RPL9 | P32969 | 1220750.16 | 2721352.568 | 1884949.248 | 2076972.95 | 0 |

| Gene | ID | s1_11 | s1_12 | s1_13 | s1_14 | s1_15 |
| --- | --- | --- | --- | --- | --- | --- |
| RPLP0 | P05388 | 1437317.15 | 4275147.12 | 5103426.195 | 5053334.25 | 0 |
| RPLP1 | P05386 | 866458.35 | 1634023.1 | 904421.313 | 1615706.29 | 0 |
| RPLP2 | P05387 | 1881171.55 | 819553.16 | 2705450.855 | 1346133.682 | 0 |
| RPN1 | P04843 | 546859.91 | 586914.93 | 690712.425 | 877433.6 | 0 |
| RPN2 | P04844 | 493560.36 | 313133.595 | 753578.3 | 593741.353 | 0 |
| RPP30 | P78346-2 | 0 | 107408.15 | 0 | 0 | 0 |
| RPRD1A | Q96P16 | 703495.65 | 285667.25 | 929922.66 | 470003.344 | 0 |
| RPRD1B | Q9NQG5 | 655098.027 | 315571.107 | 732065.87 | 502811.48 | 0 |
| RPRD2 | Q5VT52-2 | 0 | 0 | 0 | 0 | 0 |
| RPRD2 | Q5VT52-3 | 46799.863 | 46704.008 | 0 | 33256.414 | 0 |
| RPS10 | P46783 | 1165210.57 | 352320.505 | 1657268.671 | 711808.949 | 0 |
| RPS11 | P62280 | 950371.5 | 559987.234 | 667947.35 | 961272.566 | 0 |
| RPS12 | P25398 | 864741.023 | 618570.32 | 807677.111 | 607525.71 | 0 |
| RPS13 | P62277 | 780900.7 | 1029046.193 | 1308705.34 | 1501715.85 | 0 |
| RPS14 | P62263 | 799065.94 | 53210.902 | 1409105.6 | 140050.53 | 0 |
| RPS15 | P62841 | 814106.75 | 1211490.4 | 1090690.29 | 1063013.36 | 0 |
| RPS15A | P62244 | 460811.97 | 618976.517 | 924883.8 | 529029.44 | 0 |
| RPS16 | P62249 | 0 | 233223.044 | 377522.61 | 0 | 0 |
| RPS17 | P08708 | 507609.72 | 3533846.17 | 1095258.82 | 2712904.635 | 0 |
| RPS18 | P62269 | 0 | 83417.85 | 74135.63 | 0 | 0 |
| RPS19 | P39019 | 0 | 0 | 0 | 0 | 0 |
| RPS2 | P15880 | 833043.32 | 929318.97 | 1410840.52 | 1325687.69 | 0 |
| RPS20 | P60866 | 0 | 0 | 61081.496 | 0 | 0 |
| RPS20 | P60866-2 | 0 | 85848.445 | 99816.77 | 0 | 0 |
| RPS21 | P63220 | 56611.19 | 121681.31 | 60502.895 | 184941.895 | 0 |
| RPS23 | P62266 | 0 | 453948.57 | 290786.25 | 476221.352 | 0 |
| RPS24 | P62847-2 | 1414593.39 | 938880.378 | 1736243.111 | 1336056.47 | 0 |
| RPS25 | P62851 | 0 | 76115.836 | 86919.49 | 0 | 0 |
| RPS26 | P62854 | 0 | 1400407.97 | 65487.098 | 1399049.4 | 0 |
| RPS27 | P42677 | 0 | 171911.8 | 135177.47 | 0 | 0 |
| RPS27A | P62979 | 5389678.2 | 4139417.58 | 18284160.72 | 5483070.1 | 0 |
| RPS27L | Q71UM5 | 0 | 0 | 0 | 0 | 0 |
| RPS28 | P62857 | 0 | 0 | 0 | 0 | 0 |
| RPS29 | P62273 | 0 | 0 | 0 | 0 | 0 |
| RPS3 | P23396 | 2278153.25 | 2006407.73 | 2832527.75 | 2556295.14 | 0 |
| RPS3A | P61247 | 1680780.88 | 3577855.09 | 1973054.438 | 3696464.79 | 0 |
| RPS4X | P62701 | 1358138.95 | 880408.576 | 1613615.09 | 1394914.295 | 0 |
| RPS4Y1 | P22090 | 0 | 63359.156 | 79441.812 | 180321.63 | 0 |
| RPS5 | P46782 | 235600.93 | 574567.016 | 808771.652 | 612901.636 | 0 |
| RPS6 | P62753 | 106943.48 | 880530.67 | 1027975.14 | 807333.695 | 0 |
| RPS6KA1 | Q15418-2 | 0 | 0 | 0 | 0 | 0 |
| RPS6KA3 | P51812 | 0 | 0 | 0 | 0 | 0 |
| RPS6KB1 | P23443-2 | 0 | 0 | 0 | 0 | 0 |

| Gene | ID | s1_11 | s1_12 | s1_13 | s1_14 | s1_15 |
|---|---|---|---|---|---|---|
| RPS7 | P62081 | 1610706.74 | 2276667.695 | 1621973.445 | 2453009.05 | 0 |
| RPS8 | P62241 | 888801.69 | 661557.11 | 1243053.7 | 810529.324 | 0 |
| RPS9 | P46781 | 0 | 169470.31 | 1019911.906 | 0 | 0 |
| RPSA | P08865 | 2104675.82 | 2410313.75 | 2845549.27 | 2121717.21 | 0 |
| RPTOR | Q8N122-3 | 0 | 0 | 0 | 0 | 0 |
| RPUSD2 | Q8IZ73 | 0 | 64124.117 | 0 | 0 | 0 |
| RRAGA | Q7L523 | 0 | 0 | 0 | 0 | 0 |
| RRAGC | Q9HB90 | 0 | 0 | 0 | 61315.133 | 0 |
| RRAGD | Q9NQL2 | 0 | 0 | 0 | 0 | 0 |
| RRAS | P10301 | 0 | 0 | 202207.83 | 0 | 0 |
| RRAS2 | P62070-3 | 0 | 0 | 0 | 0 | 0 |
| RRBP1 | Q9P2E9 | 273618.38 | 196686.958 | 668114.943 | 452260.355 | 0 |
| RRM1 | P23921 | 442445.2 | 516050.406 | 375451.94 | 350770.88 | 0 |
| RRM2 | P31350-2 | 395001.34 | 362710.62 | 0 | 286454.1 | 0 |
| RRM2B | Q7LG56-6 | 0 | 73036.41 | 0 | 0 | 0 |
| RRP12 | Q5JTH9-2 | 0 | 0 | 0 | 0 | 0 |
| RRP15 | Q9Y3B9 | 0 | 0 | 0 | 0 | 0 |
| RRP1B | Q14684-2 | 0 | 180008.423 | 12794.868 | 93726.13 | 0 |
| RRP7A | Q9Y3A4 | 0 | 0 | 0 | 0 | 0 |
| RRP9 | O43818 | 0 | 0 | 0 | 152024.77 | 0 |
| RRS1 | Q15050 | 0 | 0 | 0 | 0 | 0 |
| RSBN1 | Q5VWQ0 | 0 | 0 | 0 | 0 | 0 |
| RSBN1L | Q6PCB5 | 0 | 0 | 0 | 0 | 0 |
| RSC1A1 | Q92681 | 0 | 0 | 0 | 0 | 0 |
| RSF1 | Q96T23-2 | 39631.258 | 138671.367 | 0 | 92730.58 | 0 |
| RSL1D1 | O76021 | 0 | 2412666.2 | 0 | 0 | 0 |
| RSL24D1 | Q9UHA3 | 0 | 34523.184 | 62021.42 | 0 | 0 |
| RSRC2 | Q7L4I2-2 | 0 | 0 | 0 | 0 | 0 |
| RSU1 | Q15404 | 220569.22 | 227573.44 | 352722.88 | 389365.97 | 0 |
| RSU1 | Q15404-2 | 0 | 54322.54 | 64673.547 | 61240.586 | 0 |
| RTCA | O00442-2 | 0 | 138297.19 | 226884.705 | 118776.79 | 0 |
| RTCB | Q9Y3I0 | 276917.306 | 544932.336 | 351348.54 | 612338.594 | 0 |
| RTF1 | Q92541 | 335455.97 | 233222.247 | 235610.56 | 180796.28 | 0 |
| RTF2 | Q9BY42 | 0 | 0 | 0 | 0 | 0 |
| RTKN | Q9BST9-2 | 0 | 0 | 0 | 0 | 0 |
| RTKN | Q9BST9 | 0 | 0 | 0 | 0 | 0 |
| RTL1 | A6NKG5 | 0 | 0 | 0 | 0 | 0 |
| RTN1 | Q16799 | 0 | 90192.53 | 0 | 0 | 0 |
| RTN1 | Q16799-3 | 0 | 0 | 0 | 0 | 0 |
| RTN1 | Q16799-2 | 0 | 0 | 0 | 0 | 0 |
| RTN2 | O75298 | 0 | 0 | 0 | 0 | 0 |
| RTN2 | O75298-3 | 55123.54 | 0 | 0 | 0 | 0 |
| RTN3 | O95197-2 | 0 | 0 | 0 | 0 | 0 |

| Gene | ID | s1_11 | s1_12 | s1_13 | s1_14 | s1_15 |
|---|---|---|---|---|---|---|
| RTN3 | O95197-3 | 0 | 0 | 0 | 0 | 0 |
| RTN4 | Q9NQC3 | 635514.795 | 526759.878 | 690455.936 | 698041.99 | 52720.812 |
| RTN4 | Q9NQC3-2 | 641244.445 | 508184.6 | 711701.805 | 764998.79 | 52720.812 |
| RTN4 | Q9NQC3-3 | 97737.85 | 0 | 104018.445 | 88404.07 | 52690.17 |
| RTN4IP1 | Q8WWV3-2 | 0 | 0 | 0 | 0 | 0 |
| RTRAF | Q9Y224 | 442069.8 | 599262.914 | 724043.29 | 759034.55 | 0 |
| RUFY1 | Q96T51 | 0 | 0 | 0 | 0 | 0 |
| RUNX1T1 | Q06455-2 | 0 | 0 | 0 | 0 | 0 |
| RUSF1 | Q96GQ5 | 0 | 0 | 23823.414 | 0 | 0 |
| RUVBL1 | Q9Y265 | 1969660.6 | 580245.14 | 1412979.316 | 858117.37 | 0 |
| RUVBL2 | Q9Y230 | 672144.71 | 325129.362 | 456651.7 | 405321.384 | 0 |
| RUVBL2 | Q9Y230-2 | 0 | 0 | 0 | 0 | 0 |
| RXRA | P19793-2 | 0 | 0 | 0 | 78752.47 | 0 |
| RXRB | P28702-3 | 0 | 0 | 0 | 65203.65 | 0 |
| RYR1 | P21817-2 | 65162.44 | 0 | 0 | 0 | 0 |
| RYR3 | Q15413-2 | 56857.95 | 0 | 0 | 0 | 0 |
| S100A1 | P23297 | 0 | 0 | 248874.89 | 295130.34 | 0 |
| S100A10 | P60903 | 0 | 0 | 350974.6 | 148788.897 | 0 |
| S100A11 | P31949 | 390214.03 | 877181.3 | 200482.27 | 1126425.713 | 0 |
| S100A12 | P80511 | 0 | 0 | 0 | 0 | 0 |
| S100A13 | Q99584 | 0 | 0 | 0 | 0 | 0 |
| S100A16 | Q96FQ6 | 0 | 0 | 0 | 0 | 0 |
| S100A3 | P33764 | 0 | 0 | 0 | 0 | 0 |
| S100A4 | P26447 | 0 | 0 | 0 | 0 | 0 |
| S100A6 | P06703 | 0 | 0 | 0 | 0 | 0 |
| S100A7 | P31151 | 0 | 0 | 0 | 0 | 0 |
| S100A7L2 | Q5SY68 | 0 | 0 | 0 | 0 | 0 |
| S100A8 | P05109 | 0 | 0 | 0 | 0 | 0 |
| S100A9 | P06702 | 0 | 0 | 0 | 0 | 96915.61 |
| S100B | P04271 | 0 | 75898.375 | 164646.6 | 164382.69 | 0 |
| S100P | P25815 | 0 | 0 | 0 | 0 | 0 |
| SAA1 | P0DJI8 | 0 | 0 | 0 | 0 | 0 |
| SAAL1 | Q96ER3 | 0 | 0 | 0 | 0 | 0 |
| SACM1L | Q9NTJ5 | 0 | 121121.55 | 42844.82 | 112848.76 | 0 |
| SACS | Q9NZJ4-2 | 0 | 0 | 0 | 0 | 0 |
| SACS | Q9NZJ4 | 0 | 0 | 0 | 0 | 0 |
| SAE1 | Q9UBE0 | 706065.25 | 529441.391 | 550635.37 | 454534.38 | 0 |
| SAE1 | Q9UBE0-2 | 0 | 0 | 0 | 0 | 0 |
| SAFB | Q15424-3 | 1004619.46 | 385066.8 | 655058.56 | 552055.27 | 0 |
| SAFB2 | Q14151 | 639109.1 | 239516.36 | 333980.24 | 241166.354 | 0 |
| SALL1 | Q9NSC2-2 | 0 | 0 | 0 | 0 | 0 |
| SAMD1 | Q6SPF0 | 0 | 0 | 0 | 0 | 0 |
| SAMD4A | Q9UPU9-2 | 0 | 0 | 0 | 0 | 0 |

| Gene | ID | s1_11 | s1_12 | s1_13 | s1_14 | s1_15 |
|---|---|---|---|---|---|---|
| SAMD4B | Q5PRF9 | 0 | 0 | 0 | 0 | 0 |
| SAMHD1 | Q9Y3Z3 | 0 | 0 | 0 | 100051.34 | 0 |
| SAMM50 | Q9Y512 | 95045.035 | 49985.676 | 87517.111 | 67933.219 | 0 |
| SAP130 | Q9H0E3-2 | 0 | 0 | 0 | 0 | 0 |
| SAP130 | Q9H0E3-3 | 0 | 0 | 0 | 0 | 0 |
| SAP18 | O00422-2 | 271494.82 | 876896.36 | 383925.68 | 762763.665 | 0 |
| SAP30 | O75446 | 0 | 0 | 0 | 0 | 0 |
| SAP30BP | Q9UHR5-2 | 0 | 136525.64 | 0 | 0 | 0 |
| SAR1A | Q9NR31 | 218928.5 | 503050.34 | 390111.62 | 544700.8 | 0 |
| SAR1A | Q9NR31-2 | 0 | 0 | 0 | 0 | 0 |
| SAR1B | Q9Y6B6 | 0 | 0 | 0 | 0 | 0 |
| SARDH | Q9UL12 | 0 | 110254.375 | 0 | 167604.12 | 0 |
| SARDH | Q9UL12-2 | 0 | 0 | 0 | 0 | 0 |
| SARNP | P82979 | 207878.94 | 107436.13 | 0 | 89843.65 | 0 |
| SARS1 | P49591 | 278776.3 | 352443.093 | 346098.797 | 235514.39 | 0 |
| SARS2 | Q9NP81 | 0 | 111192.4 | 352030.88 | 0 | 0 |
| SART1 | O43290 | 452023.33 | 120222.31 | 0 | 133018.72 | 0 |
| SART3 | Q15020-4 | 69044.52 | 176449.855 | 415752.97 | 119795.52 | 0 |
| SASH1 | O94885 | 0 | 0 | 0 | 0 | 0 |
| SASH3 | O75995 | 0 | 0 | 0 | 0 | 0 |
| SAT2 | Q96F10 | 0 | 0 | 0 | 0 | 0 |
| SBDS | Q9Y3A5 | 0 | 134411.7 | 0 | 134245.67 | 0 |
| SBF1 | O95248-4 | 0 | 0 | 0 | 0 | 0 |
| SBNO1 | A3KN83-2 | 0 | 0 | 0 | 0 | 0 |
| SBSN | Q6UWP8 | 0 | 0 | 0 | 0 | 0 |
| SBSPON | Q8IVN8 | 0 | 0 | 0 | 0 | 0 |
| SCAF1 | Q9H7N4 | 0 | 0 | 0 | 0 | 0 |
| SCAF4 | O95104-2 | 61387.023 | 84931.815 | 67858.047 | 75839.625 | 0 |
| SCAF8 | Q9UPN6-2 | 61419.21 | 0 | 0 | 160444.25 | 0 |
| SCAI | Q8N9R8-2 | 0 | 0 | 0 | 0 | 0 |
| SCAMP1 | O15126 | 0 | 0 | 0 | 0 | 0 |
| SCAMP2 | O15127 | 0 | 0 | 0 | 0 | 0 |
| SCAMP3 | O14828 | 0 | 0 | 0 | 0 | 0 |
| SCAMP4 | Q969E2-2 | 0 | 0 | 0 | 0 | 0 |
| SCARA3 | Q6AZY7 | 0 | 0 | 0 | 0 | 0 |
| SCARA5 | Q6ZMJ2-2 | 0 | 0 | 0 | 0 | 0 |
| SCARB2 | Q14108 | 0 | 164826.39 | 0 | 146044.81 | 0 |
| SCCPDH | Q8NBX0 | 0 | 293186.1 | 306331.28 | 256075.3 | 0 |
| SCD5 | Q86SK9-2 | 0 | 0 | 0 | 0 | 0 |
| SCEL | O95171-2 | 0 | 0 | 0 | 0 | 0 |
| SCFD1 | Q8WVM8 | 245129.784 | 189553.484 | 408533.473 | 341238.487 | 0 |
| SCFD2 | Q8WU76-2 | 0 | 0 | 0 | 0 | 0 |
| SCGB2A1 | O75556 | 0 | 0 | 0 | 0 | 0 |

| Gene | ID | s1_11 | s1_12 | s1_13 | s1_14 | s1_15 |
|---|---|---|---|---|---|---|
| SCIN | Q9Y6U3 | 0 | 91345.9 | 0 | 115181.49 | 0 |
| SCIN | Q9Y6U3-3 | 0 | 0 | 0 | 0 | 0 |
| SCLY | Q96I15 | 0 | 130539.91 | 0 | 111386.61 | 0 |
| SCML2 | Q9UQR0 | 0 | 0 | 0 | 0 | 0 |
| SCN1B | Q07699 | 0 | 0 | 0 | 0 | 0 |
| SCN7A | Q01118 | 0 | 0 | 0 | 0 | 0 |
| SCOC | Q9UIL1-2 | 0 | 0 | 0 | 0 | 0 |
| SCP2 | P22307-8 | 0 | 233432.12 | 0 | 226352.69 | 0 |
| SCP2 | P22307 | 0 | 0 | 0 | 0 | 0 |
| SCPEP1 | Q9HB40 | 0 | 126550.18 | 0 | 136077.83 | 0 |
| SCPEP1 | Q9HB40-2 | 0 | 0 | 0 | 0 | 0 |
| SCRIB | Q14160-3 | 0 | 246958.33 | 0 | 317782.44 | 0 |
| SCRN1 | Q12765-2 | 386826.94 | 293189.72 | 553260 | 317058.75 | 0 |
| SCRN2 | Q96FV2-2 | 0 | 0 | 0 | 0 | 0 |
| SCRN3 | Q0VDG4-2 | 0 | 0 | 0 | 0 | 0 |
| SCUBE3 | Q8IX30-2 | 0 | 0 | 0 | 0 | 0 |
| SCYL1 | Q96KG9-2 | 0 | 0 | 0 | 0 | 0 |
| SCYL1 | Q96KG9-6 | 0 | 0 | 0 | 0 | 0 |
| SCYL2 | Q6P3W7 | 0 | 0 | 0 | 0 | 0 |
| SDC1 | P18827 | 0 | 0 | 0 | 0 | 0 |
| SDC2 | P34741 | 0 | 0 | 0 | 0 | 0 |
| SDCBP | O00560-2 | 0 | 227821.934 | 80549.23 | 227481.5 | 0 |
| SDCBP2 | Q9H190 | 0 | 0 | 0 | 0 | 0 |
| SDF2 | Q99470 | 0 | 0 | 0 | 0 | 0 |
| SDF2L1 | Q9HCN8 | 0 | 0 | 0 | 0 | 0 |
| SDF4 | Q9BRK5 | 0 | 0 | 0 | 84373.97 | 0 |
| SDHA | P31040 | 541462.167 | 318874.314 | 492687.14 | 294281.726 | 0 |
| SDHA | P31040-2 | 39626.34 | 0 | 10755.845 | 27530.219 | 0 |
| SDHB | P21912 | 0 | 156406.323 | 59565 | 198830.14 | 0 |
| SDHC | Q99643-3 | 0 | 0 | 31889.744 | 0 | 0 |
| SDK2 | Q58EX2-2 | 0 | 0 | 0 | 0 | 0 |
| SDK2 | Q58EX2-3 | 0 | 0 | 0 | 0 | 0 |
| SDR16C5 | Q8N3Y7 | 0 | 0 | 0 | 0 | 0 |
| SDR39U1 | Q9NRG7 | 0 | 59368.816 | 0 | 0 | 0 |
| SEC11A | P67812-3 | 0 | 0 | 113235.68 | 115543.924 | 0 |
| SEC13 | P55735-3 | 135738.6 | 676109.104 | 200869.53 | 760917.526 | 0 |
| SEC14L3 | Q9UDX4 | 0 | 0 | 0 | 0 | 0 |
| SEC16A | O15027-2 | 0 | 44343.15 | 58323.75 | 30138.896 | 0 |
| SEC22A | Q96IW7 | 0 | 0 | 0 | 0 | 0 |
| SEC22B | O75396 | 0 | 172115.495 | 465439.63 | 297175.98 | 0 |
| SEC23A | Q15436 | 0 | 316524.555 | 470539.65 | 528053.967 | 0 |
| SEC23IP | Q9Y6Y8 | 0 | 0 | 0 | 0 | 0 |
| SEC23IP | Q9Y6Y8-2 | 0 | 0 | 0 | 0 | 0 |

| Gene | ID | s1_11 | s1_12 | s1_13 | s1_14 | s1_15 |
|---|---|---|---|---|---|---|
| SEC24A | O95486 | 0 | 0 | 33642.49 | 0 | 0 |
| SEC24B | O95487-2 | 0 | 39737.55 | 27572.666 | 132270.594 | 0 |
| SEC24C | P53992 | 0 | 166296.58 | 35554.95 | 219645.902 | 0 |
| SEC24D | O94855-2 | 0 | 0 | 513272.1 | 63476.473 | 0 |
| SEC31A | O94979-2 | 60093.883 | 339102.26 | 386432.51 | 444830.66 | 0 |
| SEC31A | O94979-10 | 0 | 0 | 0 | 40427.305 | 0 |
| SEC61A1 | P61619 | 0 | 0 | 25332.934 | 0 | 0 |
| SEC61B | P60468 | 0 | 0 | 0 | 0 | 0 |
| SEC61G | P60059 | 0 | 0 | 0 | 0 | 0 |
| SEC62 | Q99442 | 0 | 0 | 0 | 0 | 0 |
| SEC63 | Q9UGP8 | 0 | 0 | 15514.735 | 0 | 0 |
| SEH1L | Q96EE3-1 | 84973.766 | 122821.16 | 70196.12 | 109261.984 | 0 |
| SEL1L | Q9UBV2 | 0 | 129109.862 | 73814.801 | 180272.966 | 0 |
| SELENBP1 | Q13228 | 604927.6 | 235253.94 | 666712 | 362107.94 | 0 |
| SELENBP1 | Q13228-4 | 0 | 42566.047 | 59469.965 | 52944.426 | 0 |
| SELENBP1 | Q13228-2 | 0 | 0 | 0 | 26267.787 | 0 |
| SELENOF | O60613 | 0 | 400157.2 | 0 | 427701 | 0 |
| SELENOH | Q8IZQ5 | 117782.914 | 0 | 0 | 0 | 0 |
| SELENOI | Q9C0D9 | 0 | 0 | 0 | 0 | 0 |
| SELENOW | P63302 | 0 | 112888.945 | 0 | 0 | 0 |
| SELP | P16109 | 0 | 0 | 0 | 0 | 0 |
| SEMA3C | Q99985 | 0 | 0 | 0 | 0 | 0 |
| SEMA6D | Q8NFY4-3 | 0 | 0 | 0 | 0 | 0 |
| SEMG1 | P04279-2 | 0 | 0 | 0 | 0 | 0 |
| SEMG2 | Q02383 | 0 | 0 | 0 | 0 | 0 |
| SENP1 | Q9P0U3-2 | 0 | 0 | 0 | 0 | 0 |
| SENP3 | Q9H4L4 | 0 | 38813.29 | 0 | 0 | 0 |
| SENP8 | Q96LD8 | 0 | 0 | 0 | 0 | 0 |
| SEPHS1 | P49903 | 490813.44 | 470892.25 | 494696.94 | 412433.835 | 0 |
| SEPHS1 | P49903-3 | 0 | 0 | 0 | 0 | 0 |
| SEPTIN10 | Q9P0V9-2 | 385267.034 | 185884.954 | 410307.583 | 166227.02 | 0 |
| SEPTIN11 | Q9NVA2 | 1685852.55 | 1645823.936 | 1264342.951 | 1649600.054 | 0 |
| SEPTIN2 | Q15019-2 | 1838799.24 | 817882.83 | 3162028.664 | 1449575.57 | 0 |
| SEPTIN3 | Q9UH03-2 | 0 | 0 | 0 | 0 | 0 |
| SEPTIN4 | O43236-2 | 0 | 0 | 0 | 109103.27 | 0 |
| SEPTIN5 | Q99719 | 366562.78 | 164760.973 | 514346.653 | 199018.597 | 0 |
| SEPTIN5 | Q99719-2 | 0 | 0 | 0 | 0 | 0 |
| SEPTIN6 | Q14141-2 | 1232202.36 | 377737.956 | 925432.954 | 345499.9 | 0 |
| SEPTIN7 | Q16181-2 | 1879151.4 | 2020194.386 | 2242833.26 | 2622552.336 | 0 |
| SEPTIN8 | Q92599-2 | 640488.864 | 555596.31 | 854847.67 | 549542.4 | 0 |
| SEPTIN9 | Q9UHD8-5 | 1460127.42 | 1284670.878 | 1429326.565 | 1394561.84 | 0 |
| SERBP1 | Q8NC51 | 0 | 0 | 791147.5 | 0 | 0 |
| SERBP1 | Q8NC51-3 | 277601.78 | 46053.426 | 708931.1 | 141393.243 | 0 |

| Gene | ID | s1_11 | s1_12 | s1_13 | s1_14 | s1_15 |
|---|---|---|---|---|---|---|
| SERINC1 | Q9NRX5 | 0 | 0 | 0 | 0 | 0 |
| SERPINA1 | P01009 | 0 | 214277.275 | 1262892.736 | 305882.78 | 0 |
| SERPINA10 | Q9UK55 | 0 | 0 | 0 | 0 | 0 |
| SERPINA3 | P01011 | 135992.38 | 0 | 299473.4 | 0 | 0 |
| SERPINA4 | P29622 | 0 | 0 | 0 | 0 | 0 |
| SERPINA5 | P05154 | 0 | 0 | 145682.92 | 0 | 0 |
| SERPINA6 | P08185 | 0 | 0 | 0 | 0 | 0 |
| SERPINA7 | P05543 | 0 | 0 | 0 | 0 | 0 |
| SERPINB1 | P30740 | 0 | 82976.125 | 0 | 0 | 0 |
| SERPINB10 | P48595 | 0 | 0 | 0 | 0 | 0 |
| SERPINB12 | Q96P63-2 | 0 | 0 | 0 | 0 | 0 |
| SERPINB13 | Q9UIV8 | 0 | 0 | 0 | 0 | 0 |
| SERPINB14 | P01012 | 0 | 0 | 0 | 0 | 0 |
| SERPINB2 | P05120 | 0 | 0 | 0 | 0 | 0 |
| SERPINB3 | P29508 | 0 | 0 | 0 | 0 | 0 |
| SERPINB3 | P29508-2 | 0 | 0 | 0 | 0 | 0 |
| SERPINB4 | P48594 | 0 | 0 | 0 | 0 | 0 |
| SERPINB5 | P36952 | 0 | 0 | 0 | 0 | 0 |
| SERPINB6 | P35237 | 198181.27 | 136291.1 | 346515.008 | 176165.28 | 0 |
| SERPINB7 | O75635-2 | 0 | 0 | 0 | 0 | 0 |
| SERPINB9 | P50453 | 0 | 0 | 0 | 0 | 0 |
| SERPINC1 | P01008 | 0 | 87944.586 | 162140.4 | 113806.06 | 213045.88 |
| SERPIND1 | P05546 | 0 | 0 | 0 | 0 | 0 |
| SERPINE1 | P05121-2 | 0 | 0 | 0 | 0 | 0 |
| SERPINE2 | P07093-2 | 0 | 0 | 0 | 0 | 0 |
| SERPINF1 | P36955 | 0 | 0 | 815086.25 | 198994.83 | 0 |
| SERPINF2 | P08697 | 0 | 0 | 0 | 0 | 0 |
| SERPINF2 | P08697-2 | 0 | 0 | 0 | 0 | 0 |
| SERPING1 | P05155-2 | 0 | 0 | 0 | 0 | 0 |
| SERPINH1 | P50454 | 3876990.92 | 2063253.8 | 5034517.2 | 4033273.7 | 0 |
| SERPINI1 | Q99574 | 0 | 0 | 0 | 0 | 0 |
| SESN1 | Q9Y6P5-2 | 0 | 0 | 0 | 0 | 0 |
| SESN3 | P58005-3 | 0 | 0 | 0 | 0 | 0 |
| SESTD1 | Q86VW0 | 0 | 0 | 0 | 0 | 0 |
| SET | Q01105 | 9415659 | 2131068 | 3666586.2 | 2345572.5 | 0 |
| SET | Q01105-2 | 9921914.4 | 2402984.57 | 4077636.36 | 2731717.83 | 0 |
| SETD1A | O15047 | 0 | 0 | 0 | 0 | 0 |
| SETD2 | Q9BYW2-2 | 0 | 0 | 0 | 0 | 0 |
| SETD3 | Q86TU7 | 0 | 0 | 0 | 0 | 0 |
| SETD7 | Q8WTS6 | 0 | 0 | 0 | 0 | 0 |
| SETD9 | Q8NE22-2 | 0 | 0 | 0 | 0 | 0 |
| SETDB1 | Q15047-3 | 0 | 0 | 0 | 0 | 0 |
| SF1 | Q15637-2 | 541642 | 422516.46 | 558861.543 | 466519.216 | 0 |

| Gene | ID | s1_11 | s1_12 | s1_13 | s1_14 | s1_15 |
| --- | --- | --- | --- | --- | --- | --- |
| SF1 | Q15637-5 | 309754.16 | 145610.78 | 173001.48 | 171683.92 | 0 |
| SF1 | Q15637-6 | 309754.16 | 145610.78 | 173001.48 | 171683.92 | 0 |
| SF3A1 | Q15459 | 708980.08 | 814330.74 | 873259.418 | 718992.045 | 0 |
| SF3A2 | Q15428 | 122209.58 | 112611.621 | 660050.62 | 220403.3 | 0 |
| SF3A3 | Q12874 | 902591.04 | 261716.312 | 535761.694 | 419350.6 | 0 |
| SF3B1 | O75533 | 424895.75 | 368510.487 | 694380.5 | 413285.125 | 0 |
| SF3B2 | Q13435 | 650979.36 | 447953.966 | 982550.5 | 571237.125 | 0 |
| SF3B3 | Q15393 | 693338.28 | 478044.13 | 733083.526 | 541595.2 | 0 |
| SF3B4 | Q15427 | 117128.9 | 223988.34 | 131760.49 | 392086.344 | 0 |
| SF3B5 | Q9BWJ5 | 0 | 0 | 0 | 0 | 0 |
| SF3B6 | Q9Y3B4 | 467250.22 | 74786.305 | 407830.159 | 393467.29 | 0 |
| SFN | P31947 | 719534.5 | 576329.4 | 0 | 527386.25 | 0 |
| SFN | P31947-2 | 0 | 106761 | 304992.94 | 0 | 0 |
| SFPQ | P23246 | 2188068.4 | 1258782.13 | 2792851.02 | 2104095.92 | 54831.73 |
| SFRP1 | Q8N474 | 0 | 0 | 0 | 0 | 0 |
| SFSWAP | Q12872-2 | 0 | 0 | 0 | 0 | 0 |
| SFT2D3 | Q587I9 | 0 | 0 | 0 | 0 | 0 |
| SFXN1 | Q9H9B4 | 0 | 223263.236 | 125736.4 | 0 | 0 |
| SFXN3 | Q9BWM7 | 0 | 36786.36 | 82901.33 | 64344.324 | 0 |
| SGCA | Q16586 | 0 | 0 | 0 | 0 | 0 |
| SGCA | Q16586-2 | 0 | 0 | 0 | 0 | 0 |
| SGCB | Q16585 | 0 | 0 | 0 | 0 | 0 |
| SGCD | Q92629-2 | 0 | 0 | 37755.637 | 0 | 0 |
| SGCE | O43556-3 | 0 | 0 | 0 | 0 | 0 |
| SGCG | Q13326 | 0 | 0 | 0 | 0 | 0 |
| SGPL1 | O95470 | 0 | 60565.348 | 32316.637 | 0 | 0 |
| SGSH | P51688 | 0 | 0 | 0 | 0 | 0 |
| SGTA | O43765 | 462401.66 | 226613 | 425925.22 | 255643.9 | 0 |
| SGTB | Q96EQ0 | 0 | 0 | 0 | 0 | 0 |
| SH2D4A | Q9H788-2 | 0 | 0 | 0 | 0 | 0 |
| SH3BGR | P55822 | 0 | 0 | 0 | 0 | 0 |
| SH3BGRL | O75368 | 697012.16 | 527674.382 | 1084028.46 | 887352.12 | 0 |
| SH3BGRL2 | Q9UJC5 | 0 | 0 | 0 | 0 | 0 |
| SH3BGRL3 | Q9H299 | 2413199.664 | 0 | 1770008.8 | 0 | 0 |
| SH3BP1 | Q9Y3L3-2 | 0 | 89434.445 | 0 | 89685.6 | 0 |
| SH3BP5L | Q7L8J4 | 0 | 0 | 0 | 0 | 0 |
| SH3GL1 | Q99961 | 0 | 49462.965 | 59452.203 | 0 | 0 |
| SH3GLB1 | Q9Y371-2 | 0 | 247494.407 | 48736.797 | 225383.12 | 0 |
| SH3GLB1 | Q9Y371-3 | 0 | 0 | 0 | 0 | 0 |
| SH3GLB2 | Q9NR46-2 | 0 | 48451.35 | 0 | 56087.152 | 0 |
| SH3KBP1 | Q96B97-2 | 0 | 83607.94 | 157556.86 | 94976.27 | 0 |
| SH3PXD2A | Q5TCZ1-3 | 0 | 0 | 0 | 0 | 0 |
| SH3PXD2B | A1X283 | 0 | 128516.386 | 0 | 81856.97 | 0 |

| Gene | ID | s1_11 | s1_12 | s1_13 | s1_14 | s1_15 |
|---|---|---|---|---|---|---|
| SHANK2 | Q9UPX8-3 | 0 | 0 | 0 | 0 | 0 |
| SHC1 | P29353-2 | 0 | 0 | 0 | 0 | 0 |
| SHC1 | P29353-6 | 0 | 0 | 0 | 0 | 0 |
| SHISA4 | Q96DD7 | 0 | 0 | 0 | 0 | 0 |
| SHMT1 | P34896-2 | 545427.75 | 116143.57 | 0 | 176192.73 | 0 |
| SHMT2 | P34897-3 | 609375.56 | 233132.865 | 731346.55 | 211118.58 | 0 |
| SHMT2 | P34897-2 | 0 | 0 | 0 | 0 | 0 |
| SHOC2 | Q9UQ13 | 0 | 0 | 0 | 0 | 0 |
| SHOX | O15266-2 | 0 | 0 | 0 | 0 | 0 |
| SHOX2 | O60902-2 | 0 | 0 | 0 | 0 | 0 |
| SHPK | Q9UHJ6 | 0 | 0 | 0 | 0 | 0 |
| SHROOM3 | Q8TF72 | 0 | 0 | 0 | 0 | 0 |
| SIGMAR1 | Q99720 | 0 | 0 | 0 | 0 | 0 |
| SIK2 | Q9H0K1 | 0 | 0 | 0 | 0 | 0 |
| SIK3 | Q9Y2K2-7 | 0 | 0 | 0 | 0 | 0 |
| SIN3A | Q96ST3 | 0 | 151202.33 | 167366.03 | 148759.19 | 0 |
| SIPA1 | Q96FS4 | 0 | 0 | 0 | 0 | 0 |
| SIPA1L2 | Q9P2F8 | 0 | 0 | 0 | 0 | 0 |
| SIRPA | P78324-4 | 0 | 0 | 0 | 0 | 0 |
| SIRT1 | Q96EB6-2 | 0 | 0 | 0 | 0 | 0 |
| SIRT2 | Q8IXJ6-2 | 0 | 90372.55 | 0 | 93880.836 | 0 |
| SIRT3 | Q9NTG7 | 0 | 81239.13 | 0 | 90633.11 | 0 |
| SIRT5 | Q9NXA8-2 | 0 | 0 | 0 | 0 | 0 |
| SIX1 | Q15475 | 0 | 0 | 0 | 0 | 0 |
| SIX4 | Q9UIU6 | 0 | 0 | 0 | 0 | 0 |
| SKI | P12755 | 0 | 0 | 0 | 0 | 0 |
| SKIV2L | Q15477 | 0 | 58683.543 | 12094.218 | 0 | 0 |
| SKP1 | P63208 | 414495.62 | 709986.816 | 392905.03 | 423312.2 | 0 |
| SKP1 | P63208-2 | 0 | 0 | 0 | 0 | 0 |
| SLAIN2 | Q9P270 | 0 | 0 | 0 | 0 | 0 |
| SLC12A2 | P55011-3 | 0 | 0 | 0 | 0 | 0 |
| SLC12A7 | Q9Y666 | 0 | 0 | 0 | 0 | 0 |
| SLC12A9 | Q9BXP2 | 0 | 0 | 0 | 0 | 0 |
| SLC16A1 | P53985 | 0 | 0 | 0 | 0 | 0 |
| SLC16A3 | O15427 | 0 | 0 | 0 | 0 | 0 |
| SLC1A4 | P43007-2 | 0 | 0 | 0 | 0 | 0 |
| SLC1A5 | Q15758-2 | 0 | 0 | 0 | 0 | 0 |
| SLC22A3 | O75751 | 0 | 0 | 0 | 0 | 0 |
| SLC25A1 | P53007 | 0 | 0 | 0 | 0 | 0 |
| SLC25A10 | Q9UBX3-2 | 0 | 0 | 0 | 0 | 0 |
| SLC25A11 | Q02978 | 197915.296 | 206448.954 | 173589.28 | 181913.8 | 0 |
| SLC25A12 | O75746 | 60111.61 | 38364.61 | 131304.68 | 73388.97 | 0 |
| SLC25A13 | Q9UJS0-2 | 0 | 226243.124 | 130757.957 | 253275.391 | 0 |

| Gene | ID | s1_11 | s1_12 | s1_13 | s1_14 | s1_15 |
| --- | --- | --- | --- | --- | --- | --- |
| SLC25A20 | O43772 | 0 | 0 | 0 | 0 | 0 |
| SLC25A22 | Q9H936 | 0 | 0 | 16217.47 | 0 | 0 |
| SLC25A24 | Q6NUK1 | 237385.77 | 233290.366 | 172018.29 | 390773.8 | 0 |
| SLC25A25 | Q6KCM7-2 | 0 | 0 | 0 | 0 | 0 |
| SLC25A3 | Q00325-2 | 45214.566 | 329959.114 | 145570.92 | 221984.1 | 0 |
| SLC25A3 | Q00325 | 45213.09 | 37143.31 | 151683.9 | 0 | 0 |
| SLC25A4 | P12235 | 210779.64 | 849634.71 | 1010818.41 | 801201.53 | 162352.47 |
| SLC25A42 | Q86VD7 | 0 | 0 | 0 | 0 | 0 |
| SLC25A46 | Q96AG3 | 0 | 0 | 0 | 0 | 0 |
| SLC25A5 | P05141 | 648802.42 | 837693.65 | 997566.53 | 1227404.33 | 160810.52 |
| SLC25A6 | P12236 | 648262.02 | 855865.11 | 1070477.33 | 1224681.01 | 160810.52 |
| SLC26A2 | P50443 | 0 | 0 | 0 | 0 | 0 |
| SLC27A1 | Q6PCB7 | 0 | 0 | 0 | 0 | 0 |
| SLC27A3 | Q5K4L6-2 | 0 | 0 | 0 | 0 | 0 |
| SLC27A3 | Q5K4L6 | 0 | 0 | 0 | 0 | 0 |
| SLC27A4 | Q6P1M0-2 | 0 | 0 | 21605.066 | 0 | 0 |
| SLC27A5 | Q9Y2P5-2 | 0 | 0 | 0 | 0 | 0 |
| SLC29A4 | Q7RTT9-2 | 0 | 0 | 0 | 0 | 0 |
| SLC2A1 | P11166 | 0 | 0 | 77639.164 | 0 | 0 |
| SLC2A4 | P14672 | 0 | 0 | 0 | 0 | 0 |
| SLC2A5 | P22732 | 0 | 0 | 0 | 0 | 0 |
| SLC30A5 | Q8TAD4-3 | 0 | 0 | 0 | 0 | 0 |
| SLC30A6 | Q6NXT4-2 | 0 | 0 | 0 | 0 | 0 |
| SLC30A7 | Q8NEW0 | 0 | 0 | 0 | 0 | 0 |
| SLC30A9 | Q6PML9 | 0 | 0 | 0 | 0 | 0 |
| SLC35B1 | P78383-2 | 0 | 0 | 0 | 0 | 0 |
| SLC35B4 | Q969S0-2 | 0 | 0 | 0 | 0 | 0 |
| SLC35E1 | Q96K37 | 0 | 0 | 0 | 0 | 0 |
| SLC37A4 | O43826-2 | 0 | 0 | 0 | 0 | 0 |
| SLC38A10 | Q9HBR0 | 0 | 0 | 0 | 0 | 0 |
| SLC38A2 | Q96QD8-2 | 0 | 0 | 0 | 0 | 0 |
| SLC39A14 | Q15043-2 | 0 | 0 | 0 | 0 | 0 |
| SLC39A6 | Q13433-2 | 0 | 0 | 0 | 0 | 0 |
| SLC39A7 | Q92504 | 0 | 0 | 0 | 0 | 0 |
| SLC3A2 | P08195-3 | 0 | 0 | 0 | 0 | 0 |
| SLC3A2 | P08195-2 | 0 | 0 | 14550.989 | 0 | 0 |
| SLC41A3 | Q96GZ6-2 | 0 | 0 | 0 | 0 | 0 |
| SLC44A1 | Q8WWI5-2 | 0 | 0 | 0 | 0 | 0 |
| SLC44A2 | Q8IWA5-3 | 0 | 104493.664 | 205268.12 | 156929 | 0 |
| SLC44A2 | Q8IWA5-2 | 0 | 0 | 27802.912 | 18027.047 | 0 |
| SLC4A1 | P02730 | 0 | 0 | 47179.49 | 97866.086 | 0 |
| SLC4A1AP | Q9BWU0 | 0 | 0 | 0 | 0 | 0 |
| SLC4A3 | P48751-2 | 0 | 0 | 0 | 0 | 0 |

| Gene | ID | s1_11 | s1_12 | s1_13 | s1_14 | s1_15 |
|---|---|---|---|---|---|---|
| SLC4A7 | Q9Y6M7-12 | 0 | 0 | 0 | 0 | 0 |
| SLC66A3 | Q8N755 | 0 | 0 | 0 | 0 | 0 |
| SLC6A20 | Q9NP91-2 | 0 | 0 | 0 | 0 | 0 |
| SLC7A2 | P52569-2 | 0 | 0 | 0 | 0 | 0 |
| SLC9A3R1 | O14745 | 0 | 0 | 0 | 0 | 0 |
| SLC9A3R2 | Q15599-2 | 0 | 0 | 0 | 0 | 0 |
| SLIRP | Q9GZT3-2 | 0 | 0 | 0 | 0 | 0 |
| SLIT2 | O94813-2 | 0 | 0 | 0 | 0 | 0 |
| SLIT3 | O75094-2 | 0 | 0 | 0 | 0 | 0 |
| SLK | Q9H2G2-2 | 0 | 136554.2 | 0 | 122741.03 | 0 |
| SLMAP | Q14BN4-2 | 31825.268 | 0 | 0 | 0 | 0 |
| SLTM | Q9NWH9 | 23022.193 | 24177.854 | 33209.562 | 32498.166 | 0 |
| SLU7 | O95391 | 0 | 0 | 0 | 0 | 0 |
| SMAD1 | Q15797 | 0 | 90650.086 | 0 | 0 | 0 |
| SMAD2 | Q15796-2 | 0 | 98687.266 | 0 | 0 | 0 |
| SMAD3 | P84022 | 0 | 0 | 0 | 0 | 0 |
| SMAD4 | Q13485 | 0 | 153023.77 | 0 | 108351.53 | 0 |
| SMAP | O00193 | 0 | 0 | 0 | 0 | 0 |
| SMAP1 | Q8IYB5-2 | 0 | 0 | 0 | 0 | 0 |
| SMARCA1 | P28370 | 0 | 101082.36 | 0 | 0 | 0 |
| SMARCA1 | P28370-2 | 0 | 0 | 0 | 0 | 0 |
| SMARCA2 | P51531-2 | 60300.242 | 297304.82 | 383541.316 | 314107.754 | 0 |
| SMARCA4 | P51532-2 | 562800.09 | 304817.812 | 386855.812 | 226612.76 | 0 |
| SMARCA5 | O60264 | 73089.7 | 177415.541 | 268456.639 | 181044.23 | 0 |
| SMARCAD1 | Q9H4L7-2 | 0 | 0 | 0 | 0 | 0 |
| SMARCB1 | Q12824-2 | 105152.07 | 470955.97 | 300832.61 | 276738.56 | 0 |
| SMARCC1 | Q92922 | 1112373.98 | 1150970.856 | 1102949.698 | 1360548.26 | 0 |
| SMARCC2 | Q8TAQ2-2 | 392493.3 | 328951.44 | 465793.34 | 493440.993 | 0 |
| SMARCC2 | Q8TAQ2 | 130120.19 | 104677 | 72781.35 | 84419.945 | 0 |
| SMARCD1 | Q96GM5-2 | 141182.77 | 483042.72 | 376987.34 | 452598.94 | 0 |
| SMARCD2 | Q92925 | 0 | 397660.8 | 287031.12 | 441328.5 | 0 |
| SMARCD2 | Q92925-2 | 132242.73 | 88424.88 | 85046.85 | 0 | 0 |
| SMARCD3 | Q6STE5-2 | 0 | 397660.8 | 287031.12 | 441328.5 | 0 |
| SMARCD3 | Q6STE5 | 133544.55 | 90522.47 | 85884.055 | 0 | 0 |
| SMARCE1 | Q969G3-2 | 1262036.9 | 389284.8 | 600654.3 | 542131.598 | 0 |
| SMARCE1 | Q969G3-3 | 145796.98 | 102044.164 | 74717.69 | 87900.07 | 0 |
| SMC1A | Q14683 | 49178.332 | 285478.146 | 481497.29 | 248311.912 | 0 |
| SMC2 | O95347-2 | 0 | 164215.405 | 193469.857 | 112594.28 | 0 |
| SMC3 | Q9UQE7 | 354147.24 | 246408.954 | 431105.86 | 266466.476 | 0 |
| SMC4 | Q9NTJ3 | 0 | 82415.734 | 0 | 81022.74 | 0 |
| SMC4 | Q9NTJ3-2 | 0 | 60451.6 | 61727.098 | 0 | 0 |
| SMC6 | Q96SB8-2 | 0 | 37664.473 | 42521.824 | 0 | 0 |
| SMCHD1 | A6NHR9 | 0 | 204723.264 | 38194.418 | 118592.76 | 0 |

| Gene | ID | s1_11 | s1_12 | s1_13 | s1_14 | s1_15 |
|---|---|---|---|---|---|---|
| SMCHD1 | A6NHR9-2 | 0 | 0 | 0 | 0 | 0 |
| SMDT1 | Q9H4I9 | 0 | 0 | 0 | 0 | 0 |
| SMIM20 | Q8N5G0-2 | 0 | 0 | 0 | 0 | 0 |
| SMN1 | Q16637-2 | 0 | 0 | 0 | 0 | 0 |
| SMNDC1 | O75940 | 574269.9 | 104058.65 | 346197.66 | 169564.98 | 0 |
| SMPD4 | Q9NXE4-4 | 0 | 0 | 22238.004 | 0 | 0 |
| SMPX | Q9UHP9 | 0 | 0 | 0 | 0 | 0 |
| SMS | P52788 | 437213.84 | 284159 | 0 | 225962.77 | 0 |
| SMS | P52788-2 | 0 | 0 | 0 | 0 | 0 |
| SMTN | P53814-5 | 0 | 0 | 0 | 0 | 0 |
| SMTN | P53814-2 | 0 | 0 | 0 | 0 | 0 |
| SMTNL1 | A8MU46 | 0 | 0 | 0 | 0 | 0 |
| SMTNL2 | Q2TAL5 | 0 | 0 | 0 | 0 | 0 |
| SMU1 | Q2TAY7 | 819355.56 | 487714.885 | 670634.506 | 402092 | 0 |
| SMU1 | Q2TAY7-2 | 0 | 0 | 0 | 0 | 0 |
| SMYD1 | Q8NB12 | 36553.527 | 0 | 0 | 0 | 0 |
| SMYD3 | Q9H7B4-3 | 0 | 0 | 0 | 0 | 0 |
| SMYD5 | Q6GMV2 | 0 | 0 | 0 | 0 | 0 |
| SNAP23 | O00161 | 0 | 115600.48 | 0 | 113657.45 | 0 |
| SNAP23 | O00161-2 | 0 | 0 | 0 | 0 | 0 |
| SNAP25 | P60880 | 0 | 0 | 0 | 0 | 0 |
| SNAP29 | O95721 | 0 | 0 | 0 | 0 | 0 |
| SNAP47 | Q5SQN1-4 | 0 | 0 | 0 | 0 | 0 |
| SNAPIN | O95295 | 0 | 0 | 0 | 0 | 0 |
| SNCA | P37840 | 0 | 0 | 0 | 0 | 0 |
| SNCG | O76070 | 0 | 60200.95 | 192263.11 | 0 | 0 |
| SND1 | Q7KZF4 | 893016.984 | 1254023.12 | 1868999.76 | 1459677.327 | 0 |
| SNF8 | Q96H20-2 | 0 | 0 | 0 | 0 | 0 |
| SNIP1 | Q8TAD8 | 0 | 0 | 0 | 0 | 0 |
| SNRNP200 | O75643 | 513730.5 | 530876.35 | 706572.646 | 485516.087 | 0 |
| SNRNP27 | Q8WVK2 | 0 | 0 | 0 | 0 | 0 |
| SNRNP40 | Q96DI7 | 933484.41 | 222554.85 | 444837.07 | 316555.477 | 0 |
| SNRNP48 | Q6IEG0 | 0 | 0 | 0 | 0 | 0 |
| SNRNP70 | P08621 | 248783.88 | 1038595.64 | 592543.972 | 102080.89 | 0 |
| SNRPA | P09012 | 699230.06 | 434771.406 | 543125.25 | 512618.044 | 0 |
| SNRPA1 | P09661 | 1192615.1 | 705040.124 | 1268179.4 | 1121267.805 | 0 |
| SNRPB | P14678-2 | 48720.863 | 305555.943 | 298663.656 | 70851.836 | 0 |
| SNRPB2 | P08579 | 0 | 83975.13 | 252230.92 | 25431.584 | 0 |
| SNRPC | P09234 | 0 | 61824.586 | 54830.72 | 0 | 0 |
| SNRPD1 | P62314 | 542764.5 | 595905.86 | 498657.306 | 360333.398 | 0 |
| SNRPD2 | P62316 | 1209683.22 | 285822.9 | 792836.235 | 675538.63 | 0 |
| SNRPD3 | P62318-2 | 1013968.88 | 633478.46 | 1033153.17 | 479549.388 | 0 |
| SNRPE | P62304 | 155823.39 | 535926.19 | 689878.54 | 602292.825 | 0 |

| Gene | ID | s1_11 | s1_12 | s1_13 | s1_14 | s1_15 |
| --- | --- | --- | --- | --- | --- | --- |
| SNRPF | P62306 | 0 | 0 | 0 | 0 | 0 |
| SNRPGP15 | A8MWD9 | 1007335.18 | 505999.85 | 894211.73 | 643292.89 | 0 |
| SNTA1 | Q13424 | 57324.01 | 0 | 0 | 0 | 0 |
| SNTB1 | Q13884 | 0 | 0 | 0 | 0 | 0 |
| SNTB2 | Q13425 | 0 | 0 | 0 | 0 | 0 |
| SNU13 | P55769 | 0 | 0 | 0 | 0 | 0 |
| SNW1 | Q13573 | 470338.75 | 389783.016 | 432141.24 | 404874.983 | 0 |
| SNX1 | Q13596-2 | 0 | 0 | 0 | 0 | 0 |
| SNX12 | Q9UMY4-1 | 0 | 115755.625 | 0 | 126389.414 | 0 |
| SNX17 | Q15036-2 | 0 | 226447.02 | 41841.69 | 177024.34 | 0 |
| SNX18 | Q96RF0-2 | 0 | 0 | 300696.47 | 0 | 0 |
| SNX2 | O60749 | 0 | 0 | 0 | 0 | 0 |
| SNX2 | O60749-2 | 0 | 0 | 0 | 0 | 0 |
| SNX27 | Q96L92-3 | 0 | 34448.066 | 0 | 150198.17 | 0 |
| SNX3 | O60493 | 0 | 81127.984 | 0 | 40257.004 | 0 |
| SNX30 | Q5VWJ9 | 0 | 0 | 0 | 0 | 0 |
| SNX4 | O95219-2 | 0 | 0 | 0 | 0 | 0 |
| SNX5 | Q9Y5X3 | 0 | 0 | 221881.98 | 0 | 0 |
| SNX6 | Q9UNH7 | 347551.12 | 268751 | 412827.964 | 377472.423 | 0 |
| SNX6 | Q9UNH7-2 | 0 | 0 | 0 | 0 | 0 |
| SNX8 | Q9Y5X2 | 0 | 0 | 0 | 0 | 0 |
| SNX9 | Q9Y5X1 | 0 | 192159.217 | 78889.375 | 171027.25 | 0 |
| SOAT1 | P35610-2 | 0 | 0 | 0 | 0 | 0 |
| SOD1 | P00441 | 67320.48 | 0 | 41935.07 | 111585.244 | 0 |
| SOD2 | P04179 | 0 | 153324.72 | 0 | 0 | 0 |
| SOD2 | P04179-3 | 0 | 0 | 0 | 0 | 0 |
| SOD3 | P08294 | 0 | 0 | 0 | 0 | 0 |
| SON | P18583-2 | 400844.69 | 221089.305 | 187712.63 | 444450.294 | 0 |
| SORBS1 | Q9BX66-2 | 0 | 0 | 0 | 0 | 0 |
| SORBS1 | Q9BX66-10 | 0 | 61240.58 | 72025.64 | 99368.13 | 0 |
| SORBS1 | Q9BX66-11 | 0 | 60287.883 | 71114.04 | 98738.59 | 0 |
| SORBS1 | Q9BX66-6 | 0 | 50314.473 | 68837.5 | 104448.03 | 0 |
| SORBS2 | O94875-11 | 0 | 0 | 0 | 0 | 0 |
| SORBS2 | O94875-10 | 0 | 0 | 67375.16 | 0 | 0 |
| SORBS3 | O60504-2 | 0 | 0 | 0 | 0 | 0 |
| SORBS3 | O60504 | 0 | 0 | 0 | 0 | 0 |
| SORCS2 | Q96PQ0 | 0 | 0 | 0 | 0 | 0 |
| SORD | Q00796 | 351196.9 | 314551.8 | 612606.82 | 236570.05 | 0 |
| SORD | Q00796-2 | 0 | 0 | 0 | 0 | 0 |
| SORT1 | Q99523-2 | 0 | 0 | 0 | 0 | 0 |
| SOS2 | Q07890-2 | 0 | 0 | 0 | 0 | 0 |
| SOX5 | P35711-2 | 0 | 49255.953 | 0 | 22280.076 | 0 |
| SOX6 | P35712-2 | 0 | 0 | 0 | 0 | 0 |

| Gene | ID | s1_11 | s1_12 | s1_13 | s1_14 | s1_15 |
| --- | --- | --- | --- | --- | --- | --- |
| SOX9 | P48436 | 0 | 0 | 0 | 0 | 0 |
| SP1 | P08047-3 | 0 | 37648.33 | 0 | 0 | 0 |
| SP2 | Q02086-2 | 0 | 0 | 0 | 0 | 0 |
| SP3 | Q02447-2 | 0 | 0 | 0 | 0 | 0 |
| SP3 | Q02447 | 0 | 0 | 0 | 0 | 0 |
| SP4 | Q02446 | 0 | 0 | 0 | 0 | 0 |
| SPAG7 | O75391 | 363382.97 | 269925.5 | 0 | 415381.84 | 0 |
| SPAG9 | O60271 | 0 | 88606.58 | 163100.03 | 110665.266 | 0 |
| SPAG9 | O60271-4 | 0 | 0 | 0 | 0 | 0 |
| SPARC | P09486 | 0 | 0 | 0 | 0 | 0 |
| SPART | Q8N0X7 | 0 | 0 | 0 | 0 | 0 |
| SPAST | Q9UBP0-2 | 0 | 0 | 0 | 0 | 0 |
| SPATA5 | Q8NB90-2 | 0 | 0 | 0 | 0 | 0 |
| SPATA8 | Q6RVD6 | 0 | 0 | 0 | 0 | 0 |
| SPATS2 | Q86XZ4 | 0 | 0 | 0 | 0 | 0 |
| SPATS2L | Q9NUQ6-3 | 0 | 127302.57 | 167040.418 | 162320.19 | 0 |
| SPC24 | Q8NBT2 | 0 | 108638.24 | 0 | 0 | 0 |
| SPC25 | Q9HBM1 | 0 | 147396.94 | 0 | 0 | 0 |
| SPCS1 | Q9Y6A9 | 0 | 0 | 0 | 0 | 0 |
| SPCS2 | Q15005 | 0 | 103754.914 | 111946.67 | 161105.23 | 0 |
| SPCS3 | P61009 | 0 | 0 | 0 | 0 | 0 |
| SPECC1L | Q69YQ0-2 | 0 | 0 | 0 | 0 | 0 |
| SPEG | Q15772-1 | 0 | 0 | 0 | 0 | 0 |
| SPG21 | Q9NZD8-2 | 0 | 0 | 0 | 0 | 0 |
| SPG7 | Q9UQ90-2 | 0 | 0 | 0 | 0 | 0 |
| SPHKAP | Q2M3C7-2 | 0 | 0 | 0 | 0 | 0 |
| SPIN1 | Q9Y657 | 0 | 424276.782 | 51527.273 | 314389.34 | 0 |
| SPIN3 | Q5JUX0 | 0 | 0 | 0 | 0 | 0 |
| SPINDOC | Q9BUA3 | 0 | 0 | 0 | 0 | 0 |
| SPNS1 | Q9H2V7-2 | 0 | 0 | 0 | 0 | 0 |
| SPP1 | P10451-4 | 0 | 0 | 0 | 0 | 0 |
| SPP1 | P10451-5 | 0 | 0 | 0 | 0 | 0 |
| SPR | P35270 | 0 | 0 | 0 | 0 | 0 |
| SPRYD4 | Q8WW59 | 0 | 0 | 0 | 0 | 0 |
| SPTA1 | P02549-2 | 0 | 0 | 0 | 0 | 0 |
| SPTAN1 | Q13813-2 | 648574.94 | 534146.25 | 1150409.6 | 899470.5 | 0 |
| SPTAN1 | Q13813-3 | 723018.94 | 627733.956 | 1292419.486 | 1087901.97 | 0 |
| SPTB | P11277-2 | 50492.06 | 0 | 17449.133 | 0 | 0 |
| SPTBN1 | Q01082 | 341609.214 | 511190.173 | 1094660.1 | 873254.003 | 0 |
| SPTBN2 | O15020-2 | 0 | 176477.53 | 37799.03 | 302961.25 | 0 |
| SPTLC1 | O15269 | 0 | 110315.54 | 296620.6 | 158156.23 | 0 |
| SPTLC2 | O15270 | 0 | 0 | 0 | 355793.62 | 0 |
| SQOR | Q9Y6N5 | 0 | 0 | 0 | 0 | 0 |

| Gene | ID | s1_11 | s1_12 | s1_13 | s1_14 | s1_15 |
| --- | --- | --- | --- | --- | --- | --- |
| SQSTM1 | Q13501 | 0 | 0 | 0 | 0 | 0 |
| SRC | P12931-2 | 0 | 147404.5 | 0 | 211224.05 | 0 |
| SREK1 | Q8WXA9-2 | 290125.23 | 198216.49 | 294375.682 | 251883.85 | 0 |
| SRGAP2 | O75044 | 0 | 73064.67 | 0 | 0 | 0 |
| SRGAP3 | O43295-2 | 0 | 0 | 0 | 53834.574 | 0 |
| SRI | P30626-2 | 0 | 171618.738 | 46349.887 | 211122.813 | 0 |
| SRL | Q86TD4 | 0 | 205120.27 | 472802.12 | 211859.5 | 0 |
| SRM | P19623 | 401126.88 | 307133.25 | 634805.227 | 325264.41 | 0 |
| SRP14 | P37108 | 5571358.88 | 4953328.28 | 7192335.12 | 6583446.4 | 0 |
| SRP19 | P09132 | 0 | 253103.3 | 0 | 175539.69 | 0 |
| SRP54 | P61011 | 0 | 270787.03 | 139329 | 211879.22 | 0 |
| SRP68 | Q9UHB9-4 | 55013.207 | 362667.52 | 265612.966 | 280769.66 | 0 |
| SRP68 | Q9UHB9-2 | 0 | 0 | 0 | 0 | 0 |
| SRP72 | O76094 | 0 | 350720.5 | 441052.49 | 1158811.9 | 0 |
| SRP9 | P49458 | 0 | 57725.223 | 37938.12 | 0 | 0 |
| SRPK1 | Q96SB4-3 | 0 | 0 | 0 | 0 | 0 |
| SRPK2 | P78362-2 | 0 | 0 | 0 | 0 | 0 |
| SRPRA | P08240-2 | 0 | 129329.39 | 0 | 0 | 0 |
| SRPRB | Q9Y5M8 | 0 | 0 | 364276.757 | 125203.375 | 0 |
| SRPX | P78539-2 | 0 | 0 | 0 | 0 | 0 |
| SRPX2 | O60687 | 0 | 0 | 0 | 0 | 0 |
| SRR | Q9GZT4 | 0 | 230269.665 | 33985.008 | 183858.03 | 0 |
| SRRM1 | Q8IYB3-2 | 159445.46 | 1305671.84 | 194009.55 | 664763.25 | 0 |
| SRRM2 | Q9UQ35 | 370665.41 | 200880.73 | 429475.06 | 236706.708 | 0 |
| SRRT | Q9BXP5-2 | 720097.43 | 515451.227 | 616684.219 | 606213.75 | 0 |
| SRSF1 | Q07955 | 1537469.14 | 433325.28 | 2280204.28 | 1875530.86 | 0 |
| SRSF10 | O75494-2 | 538618.11 | 186196.164 | 712967.304 | 512675.13 | 0 |
| SRSF11 | Q05519-2 | 1021880.03 | 255078.24 | 867048.536 | 550790.51 | 0 |
| SRSF12 | Q8WXF0 | 0 | 29440.336 | 38552.973 | 0 | 0 |
| SRSF2 | Q01130-2 | 393229.63 | 382049.897 | 714894.814 | 285653.0795 | 0 |
| SRSF3 | P84103-2 | 3760078.7 | 1767541.1 | 4995511.32 | 2739433.5 | 0 |
| SRSF4 | Q08170 | 0 | 0 | 0 | 0 | 0 |
| SRSF5 | Q13243 | 356222.22 | 738809.36 | 244035.865 | 444404.675 | 0 |
| SRSF6 | Q13247-3 | 0 | 475608.72 | 204994.09 | 127916.79 | 0 |
| SRSF7 | Q16629-2 | 3725171.7 | 1426299.53 | 4123786.58 | 2239736.9 | 0 |
| SRSF9 | Q13242 | 86203.04 | 0 | 0 | 0 | 0 |
| SS18 | Q15532-2 | 0 | 0 | 0 | 0 | 0 |
| SSB | P05455 | 1978302.61 | 1126306.174 | 2019085.264 | 1520391.5 | 0 |
| SSBP1 | Q04837 | 1313049.2 | 884172.86 | 382198.08 | 995975.01 | 0 |
| SSBP2 | P81877-2 | 0 | 0 | 0 | 0 | 0 |
| SSBP2 | P81877-4 | 0 | 0 | 0 | 0 | 0 |
| SSBP3 | Q9BWW4-2 | 0 | 33599.227 | 45220.805 | 0 | 0 |
| SSC5D | A1L4H1 | 0 | 0 | 0 | 0 | 0 |

| Gene | ID | s1_11 | s1_12 | s1_13 | s1_14 | s1_15 |
|---|---|---|---|---|---|---|
| SSPN | Q14714-3 | 0 | 0 | 0 | 0 | 0 |
| SSR1 | P43307 | 292287.47 | 560322.01 | 148006.67 | 693276.4 | 0 |
| SSR3 | Q9UNL2-2 | 0 | 0 | 310369.15 | 0 | 0 |
| SSR4 | P51571 | 0 | 228920.83 | 506839.88 | 507664.16 | 0 |
| SSRP1 | Q08945 | 752941.34 | 886200.07 | 1078771.816 | 888210.3 | 0 |
| SSU72 | Q9NP77 | 0 | 0 | 0 | 0 | 0 |
| ST13 | P50502 | 454302.5 | 226250.67 | 39436.863 | 259961.57 | 0 |
| STAB1 | Q9NY15 | 0 | 0 | 0 | 0 | 0 |
| STAC3 | Q96MF2-2 | 0 | 0 | 0 | 0 | 0 |
| STAC3 | Q96MF2 | 0 | 0 | 0 | 0 | 0 |
| STAG1 | Q8WVM7-2 | 0 | 139063.56 | 209707.11 | 86087.914 | 0 |
| STAG2 | Q8N3U4-2 | 0 | 109785.734 | 0 | 99630.02 | 0 |
| STAM | Q92783-2 | 260440.6 | 191855.818 | 66008.21 | 205976.55 | 0 |
| STAM2 | O75886 | 0 | 0 | 0 | 0 | 0 |
| STAMBP | O95630 | 0 | 0 | 0 | 0 | 0 |
| STARD3 | Q14849-2 | 0 | 0 | 0 | 0 | 0 |
| STARD7 | Q9NQZ5 | 0 | 0 | 0 | 0 | 0 |
| STAT1 | P42224 | 0 | 47716.754 | 0 | 0 | 0 |
| STAT3 | P40763-2 | 0 | 98746.6 | 240258.122 | 115178.852 | 0 |
| STAT5A | P42229-2 | 0 | 0 | 0 | 0 | 0 |
| STAT6 | P42226 | 0 | 0 | 0 | 0 | 0 |
| STATH | P02808 | 0 | 0 | 0 | 0 | 0 |
| STAU1 | O95793-2 | 97425.76 | 0 | 0 | 157891.48 | 0 |
| STAU2 | Q9NUL3-2 | 0 | 0 | 0 | 0 | 0 |
| STBD1 | O95210 | 55130.117 | 0 | 0 | 0 | 0 |
| STEAP3 | Q658P3-2 | 0 | 0 | 0 | 0 | 0 |
| STEAP4 | Q687X5-2 | 0 | 0 | 0 | 0 | 0 |
| STIM1 | Q13586-2 | 0 | 0 | 0 | 0 | 0 |
| STIM2 | Q9P246-2 | 0 | 0 | 0 | 0 | 0 |
| STING1 | Q86WV6 | 0 | 0 | 0 | 0 | 0 |
| STIP1 | P31948-2 | 1698938.4 | 1704022.43 | 815014.041 | 1350114.675 | 0 |
| STK10 | O94804 | 0 | 0 | 0 | 0 | 0 |
| STK11IP | Q8N1F8 | 0 | 0 | 0 | 0 | 0 |
| STK24 | Q9Y6E0-2 | 0 | 201567.34 | 747955.06 | 191382.94 | 0 |
| STK25 | O00506 | 0 | 165428.75 | 827336.56 | 168077.03 | 0 |
| STK25 | O00506-2 | 0 | 0 | 0 | 0 | 0 |
| STK26 | Q9P289 | 356047.25 | 258758.52 | 702064.53 | 269431.52 | 0 |
| STK3 | Q13188-2 | 213482.02 | 0 | 0 | 0 | 0 |
| STK38 | Q15208 | 0 | 0 | 0 | 0 | 0 |
| STK38L | Q9Y2H1 | 0 | 0 | 0 | 0 | 0 |
| STK39 | Q9UEW8-2 | 0 | 88876.21 | 0 | 72350.96 | 0 |
| STK4 | Q13043-2 | 184578.58 | 0 | 0 | 0 | 0 |
| STMN1 | P16949-2 | 1140332.086 | 374027.08 | 173569.29 | 186879.6 | 0 |

| Gene | ID | s1_11 | s1_12 | s1_13 | s1_14 | s1_15 |
|---|---|---|---|---|---|---|
| STOM | P27105 | 0 | 0 | 53139.637 | 0 | 0 |
| STOML2 | Q9UJZ1-2 | 422573.97 | 178620.466 | 47533.9 | 337839.35 | 0 |
| STOML2 | Q9UJZ1 | 91051.6 | 77668.54 | 93451.664 | 82851.45 | 0 |
| STON1 | Q9Y6Q2-2 | 0 | 0 | 0 | 0 | 0 |
| STRAP | Q9Y3F4-2 | 919402.752 | 272084.96 | 584067.48 | 422868.83 | 0 |
| STRBP | Q96SI9-2 | 332831.4 | 552053.75 | 612052.06 | 656581.75 | 0 |
| STRIP1 | Q5VSL9-2 | 0 | 112082.945 | 0 | 0 | 0 |
| STRIP1 | Q5VSL9 | 0 | 0 | 0 | 0 | 0 |
| STRN | O43815 | 0 | 124918.034 | 34387.453 | 87078.93 | 0 |
| STRN3 | Q13033-2 | 193492.1 | 0 | 0 | 0 | 0 |
| STRN4 | Q9NRL3-3 | 0 | 81302.17 | 0 | 76422.695 | 0 |
| STS | P08842 | 0 | 0 | 0 | 0 | 0 |
| STT3A | P46977 | 0 | 76591.78 | 77275.11 | 137885.795 | 0 |
| STT3B | Q8TCJ2 | 0 | 0 | 135025.25 | 0 | 0 |
| STUB1 | Q9UNE7 | 0 | 0 | 0 | 0 | 0 |
| STX12 | Q86Y82 | 0 | 134076.81 | 0 | 178568.61 | 0 |
| STX16 | O14662-2 | 0 | 0 | 0 | 0 | 0 |
| STX18 | Q9P2W9 | 0 | 0 | 0 | 0 | 0 |
| STX2 | P32856-2 | 0 | 0 | 0 | 0 | 0 |
| STX4 | Q12846-2 | 0 | 0 | 0 | 0 | 0 |
| STX5 | Q13190-2 | 0 | 0 | 30104.027 | 0 | 0 |
| STX7 | O15400-2 | 0 | 267914.44 | 45581.523 | 347755.3 | 0 |
| STX8 | Q9UNK0 | 0 | 0 | 0 | 0 | 0 |
| STXBP1 | P61764-2 | 0 | 138908.05 | 0 | 118952.19 | 0 |
| STXBP3 | O00186 | 0 | 0 | 0 | 0 | 0 |
| STYX | Q8WUJ0 | 0 | 0 | 0 | 0 | 0 |
| SUB1 | P53999 | 0 | 0 | 0 | 0 | 0 |
| SUCLA2 | Q9P2R7-2 | 0 | 100064.8 | 0 | 108438.414 | 0 |
| SUCLG1 | P53597 | 448283.242 | 367625.14 | 239006.508 | 403207.34 | 0 |
| SUCLG2 | Q96I99 | 355323.6 | 180243.097 | 414482.06 | 164544.1 | 0 |
| SUDS3 | Q9H7L9 | 0 | 81225.484 | 0 | 89712.23 | 0 |
| SUFU | Q9UMX1 | 0 | 0 | 0 | 0 | 0 |
| SUGP2 | Q8IX01-3 | 0 | 0 | 0 | 0 | 0 |
| SUGP2 | Q8IX01 | 52361.24 | 63692.16 | 71592.18 | 65764.02 | 0 |
| SUGP2 | Q8IX01-4 | 0 | 69534.06 | 48591.38 | 0 | 0 |
| SUGT1 | Q9Y2Z0-2 | 311477.5 | 164815.14 | 332062.72 | 180837.11 | 0 |
| SULF1 | Q8IWU6 | 0 | 0 | 0 | 0 | 0 |
| SULF2 | Q8IWU5-2 | 0 | 0 | 0 | 0 | 0 |
| SULT1A1 | P50225 | 0 | 0 | 0 | 0 | 0 |
| SULT1B1 | O43704 | 0 | 0 | 0 | 0 | 0 |
| SULT1E1 | P49888 | 0 | 0 | 0 | 0 | 0 |
| SULT2B1 | O00204-2 | 0 | 0 | 0 | 0 | 0 |
| SUMF2 | Q8NBJ7-2 | 0 | 0 | 0 | 0 | 0 |

| Gene | ID | s1_11 | s1_12 | s1_13 | s1_14 | s1_15 |
| --- | --- | --- | --- | --- | --- | --- |
| SUMO1 | P63165 | 0 | 0 | 0 | 0 | 0 |
| SUMO3 | P55854-2 | 0 | 0 | 0 | 0 | 0 |
| SUN1 | O94901-5 | 0 | 0 | 0 | 0 | 0 |
| SUN1 | O94901-8 | 28432.451 | 0 | 25753.809 | 24546.264 | 0 |
| SUN2 | Q9UH99-2 | 0 | 36112.145 | 37057.42 | 104577.664 | 0 |
| SUN2 | Q9UH99 | 0 | 0 | 90828.8 | 56573.56 | 0 |
| SUOX | P51687 | 0 | 59649.816 | 0 | 0 | 0 |
| SUPT16H | Q9Y5B9 | 624696.46 | 845839.13 | 652954.259 | 571949.738 | 0 |
| SUPT4H1 | P63272 | 0 | 0 | 0 | 0 | 0 |
| SUPT5H | O00267 | 452044.61 | 279734.686 | 355703.155 | 292246.996 | 0 |
| SUPT6H | Q7KZ85 | 0 | 244105.79 | 194030.46 | 194442.508 | 0 |
| SUPV3L1 | Q8IYB8 | 0 | 0 | 0 | 0 | 0 |
| SURF1 | Q15526 | 0 | 0 | 0 | 0 | 0 |
| SURF4 | O15260-2 | 0 | 237836 | 179400.594 | 299633.93 | 0 |
| SUZ12 | Q15022 | 0 | 0 | 0 | 0 | 0 |
| SVEP1 | Q4LDE5 | 0 | 0 | 0 | 0 | 0 |
| SVIL | O95425-3 | 38692.92 | 207082.86 | 321718.245 | 367150.36 | 0 |
| SVIL | O95425 | 0 | 45406.336 | 71620.04 | 58266.73 | 0 |
| SWAP70 | Q9UH65 | 0 | 109523.99 | 0 | 83837.98 | 0 |
| SYAP1 | Q96A49 | 0 | 0 | 0 | 0 | 0 |
| SYF2 | O95926-2 | 0 | 107636.86 | 0 | 66881.836 | 0 |
| SYMPK | Q92797 | 0 | 159815.67 | 22464.451 | 171897.7 | 0 |
| SYNC | Q9H7C4 | 0 | 0 | 0 | 0 | 0 |
| SYNCRIP | O60506 | 1047636.66 | 780349 | 1368488.37 | 709004.79 | 0 |
| SYNCRIP | O60506-3 | 0 | 165184.22 | 128374.375 | 132091.16 | 0 |
| SYNE1 | Q8NF91 | 0 | 0 | 9294.41 | 0 | 0 |
| SYNE2 | Q8WXH0-2 | 0 | 0 | 17053.457 | 19530.207 | 0 |
| SYNE3 | Q6ZMZ3-2 | 0 | 0 | 0 | 0 | 0 |
| SYNJ2BP | P57105 | 32334.3 | 144954.665 | 102203.007 | 107351.2 | 0 |
| SYNM | O15061-2 | 42107.355 | 0 | 0 | 0 | 70643.44 |
| SYNM | O15061 | 0 | 0 | 0 | 0 | 70643.44 |
| SYNPO | Q8N3V7 | 88078.48 | 110830.216 | 103241.14 | 147051.09 | 0 |
| SYNPO | Q8N3V7-2 | 87412.1 | 72031.51 | 66678.875 | 118381.82 | 0 |
| SYNPO2 | Q9UMS6-5 | 0 | 0 | 0 | 0 | 0 |
| SYNPO2 | Q9UMS6 | 0 | 0 | 0 | 0 | 0 |
| SYNPO2 | Q9UMS6-2 | 0 | 0 | 0 | 0 | 0 |
| SYNPO2L | Q9H987 | 0 | 35622.152 | 68595.484 | 0 | 0 |
| SYNPO2L | Q9H987-2 | 0 | 35240 | 67856.6 | 0 | 0 |
| SYNRG | Q9UMZ2-3 | 0 | 0 | 0 | 0 | 0 |
| SYNRG | Q9UMZ2-5 | 0 | 0 | 0 | 0 | 0 |
| SYPL1 | Q16563-2 | 0 | 0 | 0 | 0 | 0 |
| SYPL1 | Q16563 | 0 | 0 | 34732.96 | 0 | 0 |
| SYPL2 | Q5VXT5 | 37618.637 | 0 | 0 | 0 | 0 |

| Gene | ID | s1_11 | s1_12 | s1_13 | s1_14 | s1_15 |
| --- | --- | --- | --- | --- | --- | --- |
| SYPL2 | Q5VXT5-2 | 0 | 0 | 0 | 0 | 0 |
| SYT7 | O43581-3 | 0 | 0 | 0 | 0 | 0 |
| SYVN1 | Q86TM6-2 | 0 | 0 | 0 | 0 | 0 |
| TAB1 | Q15750 | 294628.38 | 111288.72 | 185038.4 | 140133.55 | 0 |
| TAB1 | Q15750-2 | 0 | 0 | 0 | 0 | 0 |
| TAB2 | Q9NYJ8-2 | 0 | 21255.756 | 28343.15 | 0 | 0 |
| TACC1 | O75410-2 | 0 | 0 | 0 | 0 | 0 |
| TACC2 | O95359-3 | 0 | 0 | 0 | 0 | 0 |
| TACC2 | O95359 | 0 | 0 | 0 | 0 | 0 |
| TACO1 | Q9BSH4 | 0 | 0 | 0 | 0 | 0 |
| TACSTD2 | P09758 | 0 | 0 | 0 | 0 | 0 |
| TAF10 | Q12962 | 0 | 0 | 0 | 0 | 0 |
| TAF15 | Q92804-2 | 0 | 586165.445 | 344876.22 | 193011.194 | 0 |
| TAF4 | O00268 | 0 | 31466.62 | 29250.053 | 0 | 0 |
| TAF5 | Q15542-2 | 0 | 0 | 0 | 0 | 0 |
| TAF6 | P49848-2 | 0 | 0 | 0 | 0 | 0 |
| TAF7 | Q15545 | 0 | 0 | 0 | 0 | 0 |
| TAF9 | Q16594 | 0 | 0 | 0 | 0 | 0 |
| TAGLN | Q01995 | 0 | 0 | 0 | 0 | 0 |
| TAGLN2 | P37802-2 | 0 | 0 | 386120.44 | 118243.72 | 0 |
| TALDO1 | P37837 | 0 | 496202.3 | 0 | 0 | 0 |
| TANC2 | Q9HCD6-2 | 0 | 0 | 0 | 0 | 0 |
| TAOK1 | Q7L7X3-3 | 0 | 0 | 0 | 0 | 0 |
| TAP1 | Q03518 | 0 | 0 | 0 | 0 | 0 |
| TAPT1 | Q6NXT6-2 | 0 | 0 | 0 | 0 | 0 |
| TARDBP | Q13148 | 400203.62 | 568696.11 | 466181.399 | 516475.148 | 0 |
| TARS1 | P26639 | 0 | 230672.14 | 168116.64 | 197453.34 | 0 |
| TARS2 | Q9BW92-2 | 0 | 0 | 0 | 0 | 0 |
| TARS3 | A2RTX5-2 | 0 | 203922.61 | 0 | 169523.16 | 0 |
| TASOR | Q9UK61-3 | 0 | 0 | 0 | 0 | 0 |
| TASOR2 | Q5VWN6-2 | 0 | 0 | 0 | 0 | 0 |
| TATDN1 | Q6P1N9 | 0 | 146998.52 | 0 | 0 | 0 |
| TATDN3 | Q17R31-2 | 0 | 0 | 0 | 0 | 0 |
| TAX1BP3 | O14907 | 0 | 0 | 301238.88 | 0 | 0 |
| TBC1D10B | Q4KMP7 | 0 | 0 | 0 | 0 | 0 |
| TBC1D13 | Q9NVG8 | 0 | 132938.2 | 157398.7 | 107631.21 | 0 |
| TBC1D15 | Q8TC07-2 | 0 | 120271.64 | 0 | 0 | 0 |
| TBC1D17 | Q9HA65-2 | 0 | 0 | 0 | 0 | 0 |
| TBC1D23 | Q9NUY8-2 | 0 | 0 | 0 | 0 | 0 |
| TBC1D24 | Q9ULP9-2 | 0 | 0 | 0 | 0 | 0 |
| TBC1D2B | Q9UPU7 | 0 | 0 | 0 | 0 | 0 |
| TBC1D31 | Q96DN5-2 | 0 | 0 | 0 | 0 | 0 |
| TBC1D4 | O60343-2 | 0 | 87069.23 | 0 | 0 | 0 |

| Gene | ID | s1_11 | s1_12 | s1_13 | s1_14 | s1_15 |
|---|---|---|---|---|---|---|
| TBC1D9B | Q66K14-2 | 0 | 0 | 0 | 0 | 0 |
| TBCA | O75347 | 35577.977 | 0 | 0 | 26125.838 | 0 |
| TBCB | Q99426 | 0 | 733129.3 | 330259 | 316184.12 | 0 |
| TBCC | Q15814 | 0 | 0 | 0 | 0 | 0 |
| TBCD | Q9BTW9-4 | 0 | 67924.45 | 0 | 0 | 0 |
| TBCE | Q15813-2 | 0 | 133071.58 | 0 | 94255.82 | 0 |
| TBCEL | Q5QJ74 | 0 | 0 | 0 | 0 | 0 |
| TBL1X | O60907 | 242502.61 | 0 | 0 | 97968.53 | 0 |
| TBL1X | O60907-2 | 242502.61 | 36075.227 | 0 | 97968.53 | 0 |
| TBL1XR1 | Q9BZK7 | 297130.164 | 143214.953 | 285666.49 | 150245.126 | 0 |
| TBL1Y | Q9BQ87 | 0 | 77323.305 | 0 | 77237.29 | 0 |
| TBL2 | Q9Y4P3 | 0 | 0 | 50826.741 | 104378.92 | 0 |
| TBL3 | Q12788 | 0 | 73718.7 | 0 | 0 | 0 |
| TBP | P20226-2 | 0 | 109316.164 | 0 | 101995.195 | 0 |
| TBPL1 | P62380 | 0 | 0 | 0 | 0 | 0 |
| TBRG4 | Q969Z0-2 | 0 | 0 | 0 | 0 | 0 |
| TBX15 | Q96SF7-2 | 0 | 0 | 0 | 0 | 0 |
| TBX15 | Q96SF7 | 0 | 0 | 0 | 0 | 0 |
| TBX18 | O95935 | 0 | 31622.646 | 0 | 0 | 0 |
| TBX21 | Q9UL17 | 0 | 0 | 0 | 0 | 0 |
| TBX3 | O15119-2 | 0 | 0 | 0 | 0 | 0 |
| TBX4 | P57082-2 | 0 | 0 | 0 | 0 | 0 |
| TCAF1 | Q9Y4C2-2 | 0 | 114182.375 | 0 | 69284.36 | 0 |
| TCAP | O15273 | 0 | 0 | 0 | 0 | 0 |
| TCEA1 | P23193 | 0 | 0 | 0 | 0 | 0 |
| TCEA2 | Q15560-2 | 0 | 0 | 0 | 0 | 0 |
| TCEA3 | O75764 | 0 | 0 | 0 | 0 | 0 |
| TCEAL3 | Q969E4 | 0 | 0 | 0 | 0 | 0 |
| TCEAL5 | Q5H9L2 | 0 | 0 | 0 | 0 | 0 |
| TCERG1 | O14776-2 | 82863.03 | 62050.11 | 0 | 0 | 0 |
| TCF12 | Q99081-3 | 41907.688 | 0 | 0 | 0 | 0 |
| TCF12 | Q99081-2 | 0 | 0 | 0 | 0 | 0 |
| TCF20 | Q9UGU0-2 | 0 | 0 | 0 | 0 | 0 |
| TCF25 | Q9BQ70 | 0 | 0 | 0 | 0 | 0 |
| TCF3 | P15923-2 | 0 | 0 | 0 | 0 | 0 |
| TCF4 | P15884-12 | 95647.11 | 38510.74 | 0 | 0 | 0 |
| TCF4 | P15884-10 | 95647.11 | 38510.74 | 0 | 0 | 0 |
| TCF7L1 | Q9HCS4 | 0 | 0 | 0 | 0 | 0 |
| TCF7L2 | Q9NQB0-16 | 0 | 0 | 0 | 0 | 0 |
| TCOF1 | Q13428-2 | 0 | 0 | 0 | 0 | 0 |
| TCP1 | P17987 | 1465868.66 | 1841979.183 | 1381572.944 | 1674392.87 | 0 |
| TCTN2 | Q96GX1-2 | 0 | 0 | 0 | 0 | 0 |
| TDP2 | O95551-2 | 0 | 0 | 0 | 0 | 0 |

| Gene | ID | s1_11 | s1_12 | s1_13 | s1_14 | s1_15 |
|---|---|---|---|---|---|---|
| TDRD3 | Q9H7E2-2 | 0 | 0 | 0 | 0 | 0 |
| TEAD1 | P28347 | 0 | 82441.47 | 0 | 88060.914 | 0 |
| TEAD2 | Q15562-2 | 0 | 0 | 0 | 0 | 0 |
| TEAD3 | Q99594 | 0 | 0 | 0 | 0 | 0 |
| TECR | Q9NZ01 | 0 | 0 | 146787.02 | 0 | 0 |
| TECRL | Q5HYJ1 | 0 | 0 | 0 | 0 | 0 |
| TELO2 | Q9Y4R8 | 0 | 0 | 0 | 0 | 0 |
| TENM3 | Q9P273 | 0 | 80993.52 | 0 | 106400.441 | 0 |
| TENM4 | Q6N022 | 0 | 98479.83 | 0 | 67738.4 | 0 |
| TERF2 | Q15554 | 0 | 0 | 0 | 0 | 0 |
| TERF2IP | Q9NYB0 | 240561.03 | 234873.38 | 220384.7 | 230096.38 | 0 |
| TES | Q9UGI8 | 274546.28 | 0 | 0 | 159879.08 | 0 |
| TES | Q9UGI8-2 | 0 | 46943.832 | 0 | 43106.137 | 0 |
| TEX10 | Q9NXF1-2 | 0 | 111365.2 | 16151.813 | 127730.272 | 0 |
| TEX264 | Q9Y6I9 | 0 | 0 | 0 | 0 | 0 |
| TEX35 | Q5T0J7 | 0 | 0 | 0 | 0 | 0 |
| TF | P02787 | 443157.5 | 194801.56 | 1184117.594 | 287659.44 | 867094.75 |
| TFAM | Q00059 | 0 | 0 | 0 | 0 | 0 |
| TFAP2A | P05549-5 | 0 | 0 | 0 | 0 | 0 |
| TFAP4 | Q01664 | 0 | 0 | 0 | 0 | 0 |
| TFCP2 | Q12800-4 | 0 | 147644.38 | 0 | 137671.45 | 0 |
| TFCP2 | Q12800-2 | 0 | 37996.86 | 43263.855 | 0 | 0 |
| TFDP1 | Q14186-2 | 0 | 0 | 0 | 0 | 0 |
| TFG | Q92734-2 | 660110.6 | 300065.986 | 834772.904 | 576458.327 | 0 |
| TFRC | P02786 | 0 | 0 | 41873.617 | 65997.61 | 0 |
| TGFB1I1 | O43294 | 0 | 0 | 36158.004 | 0 | 0 |
| TGFB2 | P61812-2 | 0 | 0 | 0 | 0 | 0 |
| TGFBI | Q15582 | 343574.154 | 401931.05 | 812754.21 | 846082.55 | 0 |
| TGM1 | P22735 | 342106.03 | 0 | 0 | 0 | 0 |
| TGM1 | P22735-2 | 0 | 0 | 0 | 0 | 0 |
| TGM2 | P21980 | 162283.098 | 97957.457 | 122650.585 | 84475.196 | 0 |
| TGM3 | Q08188 | 266092.38 | 0 | 0 | 0 | 39775.555 |
| THAP11 | Q96EK4 | 0 | 0 | 0 | 0 | 0 |
| THAP4 | Q8WY91-2 | 0 | 0 | 0 | 0 | 0 |
| THBS1 | P07996 | 0 | 554911.21 | 1056607.25 | 938342.84 | 0 |
| THBS2 | P35442 | 0 | 0 | 0 | 0 | 0 |
| THBS3 | P49746 | 0 | 0 | 0 | 0 | 0 |
| THBS4 | P35443 | 0 | 0 | 47468.008 | 0 | 0 |
| THEM6 | Q8WUY1 | 0 | 0 | 0 | 0 | 0 |
| THG1L | Q9NWX6 | 0 | 0 | 0 | 0 | 0 |
| THNSL1 | Q8IYQ7 | 0 | 0 | 0 | 0 | 0 |
| THOC1 | Q96FV9 | 0 | 0 | 0 | 0 | 0 |
| THOC2 | Q8NI27 | 0 | 0 | 0 | 116218.73 | 0 |

| Gene | ID | s1_11 | s1_12 | s1_13 | s1_14 | s1_15 |
|---|---|---|---|---|---|---|
| THOC3 | Q96J01 | 0 | 0 | 0 | 0 | 0 |
| THOC5 | Q13769 | 0 | 0 | 0 | 0 | 0 |
| THOC6 | Q86W42 | 217168.11 | 103843.36 | 187718.61 | 157625.27 | 0 |
| THOC6 | Q86W42-3 | 0 | 43537.984 | 42346.875 | 30245.107 | 0 |
| THOC7 | Q6I9Y2 | 0 | 0 | 0 | 0 | 0 |
| THOP1 | P52888 | 233741.56 | 115581.84 | 178842.81 | 141107.6 | 0 |
| THRAP3 | Q9Y2W1 | 0 | 123042.429 | 34622.918 | 29957.88 | 0 |
| THSD4 | Q6ZMP0 | 0 | 0 | 0 | 0 | 0 |
| THSD4 | Q6ZMP0-4 | 0 | 0 | 0 | 13580.845 | 0 |
| THUMPD1 | Q9NXG2 | 0 | 181568.17 | 0 | 152064.92 | 0 |
| THUMPD3 | Q9BV44 | 0 | 0 | 0 | 0 | 0 |
| THY1 | P04216 | 0 | 0 | 290761.062 | 0 | 0 |
| THYN1 | Q9P016 | 0 | 0 | 0 | 0 | 0 |
| TIA1 | P31483 | 605991.9 | 267978.587 | 558164.64 | 268687.565 | 0 |
| TIA1 | P31483-2 | 662999.14 | 306708.478 | 701352.66 | 301852.47 | 0 |
| TIAL1 | Q01085-2 | 667418.816 | 218651.54 | 500687.064 | 342808.89 | 0 |
| TICAM2 | Q86XR7-2 | 0 | 444061.47 | 137211.641 | 277593.13 | 0 |
| TIGAR | Q9NQ88 | 0 | 0 | 0 | 0 | 0 |
| TIMM13 | Q9Y5L4 | 0 | 0 | 0 | 0 | 0 |
| TIMM17B | O60830-2 | 0 | 0 | 0 | 0 | 0 |
| TIMM21 | Q9BVV7 | 0 | 0 | 0 | 0 | 0 |
| TIMM22 | Q9Y584 | 0 | 0 | 0 | 0 | 0 |
| TIMM23 | O14925 | 0 | 49239.836 | 54178.957 | 0 | 0 |
| TIMM44 | O43615 | 0 | 42850.438 | 0 | 59607.31 | 0 |
| TIMM50 | Q3ZCQ8-2 | 0 | 39121.68 | 93137.955 | 49866.613 | 0 |
| TIMM8A | O60220 | 0 | 0 | 0 | 0 | 0 |
| TIMMDC1 | Q9NPL8 | 0 | 0 | 0 | 0 | 0 |
| TIMP2 | P16035 | 0 | 0 | 0 | 0 | 0 |
| TINAGL1 | Q9GZM7 | 0 | 0 | 0 | 0 | 0 |
| TIPRL | O75663 | 0 | 324259.046 | 231414.78 | 289783.84 | 0 |
| TIPRL | O75663-2 | 0 | 0 | 0 | 0 | 0 |
| TJAP1 | Q5JTD0-2 | 0 | 0 | 0 | 0 | 0 |
| TJP1 | Q07157-2 | 85151.31 | 154916.914 | 328647.443 | 235834.923 | 0 |
| TKFC | Q3LXA3 | 0 | 116316.31 | 0 | 81431.58 | 0 |
| TKT | P29401-2 | 1079731.58 | 1143393.09 | 1536442.76 | 1128939.944 | 0 |
| TLDC2 | A0PJX2 | 0 | 0 | 0 | 0 | 0 |
| TLE1 | Q04724 | 62331.938 | 108904.828 | 58726.137 | 99838.22 | 0 |
| TLE3 | Q04726-2 | 66031.52 | 86781.23 | 40135.652 | 97394.516 | 0 |
| TLE5 | Q08117-2 | 0 | 38215.35 | 42412.49 | 0 | 0 |
| TLK2 | Q86UE8-2 | 0 | 0 | 0 | 0 | 0 |
| TLN1 | Q9Y490 | 486316.513 | 431383.085 | 852597.356 | 607870.415 | 0 |
| TLN2 | Q9Y4G6 | 257458.128 | 291315.875 | 481258.333 | 343512.569 | 0 |
| TM6SF1 | Q9BZW5 | 0 | 0 | 0 | 0 | 0 |

| Gene | ID | s1_11 | s1_12 | s1_13 | s1_14 | s1_15 |
|---|---|---|---|---|---|---|
| TM7SF2 | O76062-2 | 0 | 0 | 0 | 0 | 0 |
| TM9SF1 | O15321-2 | 0 | 0 | 0 | 0 | 0 |
| TM9SF2 | Q99805 | 0 | 97218.62 | 43187.848 | 115131.503 | 0 |
| TM9SF3 | Q9HD45 | 0 | 0 | 104986.7 | 0 | 0 |
| TM9SF4 | Q92544 | 0 | 0 | 101149.54 | 0 | 0 |
| TMA16 | Q96EY4 | 145025.67 | 100477.445 | 0 | 125568.17 | 0 |
| TMBIM6 | P55061-2 | 0 | 0 | 0 | 0 | 0 |
| TMCC1 | O94876 | 0 | 0 | 0 | 0 | 0 |
| TMCO1 | Q9UM00-1 | 0 | 0 | 0 | 0 | 0 |
| TMED1 | Q13445 | 0 | 0 | 0 | 0 | 0 |
| TMED10 | P49755 | 306199.094 | 283525.44 | 488331.67 | 534998.096 | 0 |
| TMED2 | Q15363 | 0 | 283828.016 | 128388.961 | 405281.48 | 0 |
| TMED3 | Q9Y3Q3 | 0 | 26860.688 | 37042.01 | 0 | 0 |
| TMED4 | Q7Z7H5-3 | 0 | 38510.035 | 106903.133 | 148303.277 | 0 |
| TMED5 | Q9Y3A6 | 0 | 0 | 0 | 0 | 0 |
| TMED9 | Q9BVK6 | 0 | 135883.818 | 117152.564 | 165859.59 | 0 |
| TMEM101 | Q96IK0 | 0 | 0 | 0 | 0 | 0 |
| TMEM109 | Q9BVC6 | 0 | 0 | 0 | 0 | 0 |
| TMEM11 | P17152 | 0 | 0 | 0 | 0 | 0 |
| TMEM115 | Q12893 | 0 | 0 | 0 | 0 | 0 |
| TMEM119 | Q4V9L6 | 0 | 0 | 178387.48 | 0 | 0 |
| TMEM120A | Q9BXJ8-2 | 0 | 0 | 0 | 0 | 0 |
| TMEM120B | A0PK00 | 0 | 0 | 0 | 0 | 0 |
| TMEM126A | Q9H061 | 0 | 0 | 0 | 0 | 0 |
| TMEM126B | Q8IUX1-2 | 0 | 0 | 0 | 0 | 0 |
| TMEM128 | Q5BJH2 | 0 | 0 | 0 | 0 | 0 |
| TMEM131 | Q92545 | 0 | 0 | 0 | 0 | 0 |
| TMEM143 | Q96AN5 | 0 | 0 | 0 | 0 | 0 |
| TMEM147 | Q9BVK8-2 | 0 | 0 | 0 | 0 | 0 |
| TMEM14C | Q9P0S9 | 0 | 0 | 0 | 0 | 0 |
| TMEM159 | Q96B96-2 | 0 | 0 | 0 | 0 | 0 |
| TMEM165 | Q9HC07 | 0 | 0 | 66545.805 | 0 | 0 |
| TMEM167A | Q8TBQ9 | 0 | 0 | 0 | 0 | 0 |
| TMEM168 | Q9H0V1-2 | 0 | 0 | 0 | 0 | 0 |
| TMEM186 | Q96B77 | 0 | 0 | 0 | 0 | 0 |
| TMEM192 | Q8IY95-2 | 0 | 0 | 0 | 0 | 0 |
| TMEM199 | Q8N511 | 0 | 0 | 0 | 0 | 0 |
| TMEM201 | Q5SNT2-2 | 0 | 0 | 0 | 0 | 0 |
| TMEM205 | Q6UW68 | 0 | 0 | 46139.59 | 0 | 0 |
| TMEM209 | Q96SK2-2 | 0 | 0 | 33550.42 | 0 | 0 |
| TMEM214 | Q6NUQ4-2 | 0 | 0 | 0 | 0 | 0 |
| TMEM230 | Q96A57-2 | 0 | 0 | 0 | 0 | 0 |
| TMEM231 | Q9H6L2-2 | 0 | 0 | 0 | 0 | 0 |

| Gene | ID | s1_11 | s1_12 | s1_13 | s1_14 | s1_15 |
|---|---|---|---|---|---|---|
| TMEM245 | Q9H330 | 0 | 0 | 0 | 0 | 0 |
| TMEM256 | Q8N2U0 | 0 | 0 | 0 | 0 | 0 |
| TMEM260 | Q9NX78 | 0 | 0 | 0 | 0 | 0 |
| TMEM263 | Q8WUH6 | 0 | 29468.738 | 182374.188 | 48241.457 | 0 |
| TMEM30A | Q9NV96 | 0 | 0 | 0 | 0 | 0 |
| TMEM33 | P57088 | 0 | 0 | 127636.51 | 0 | 0 |
| TMEM35A | Q53FP2 | 0 | 0 | 0 | 0 | 0 |
| TMEM38A | Q9H6F2 | 0 | 0 | 0 | 0 | 0 |
| TMEM38B | Q9NVV0 | 0 | 0 | 0 | 0 | 0 |
| TMEM39A | Q9NV64 | 0 | 0 | 0 | 0 | 0 |
| TMEM41B | Q5BJD5 | 0 | 0 | 0 | 0 | 0 |
| TMEM43 | Q9BTV4 | 289604.95 | 303817.078 | 496513.248 | 539777.24 | 0 |
| TMEM59L | Q9UK28 | 0 | 0 | 0 | 0 | 0 |
| TMEM65 | Q6PI78 | 0 | 0 | 0 | 0 | 0 |
| TMEM68 | Q96MH6 | 0 | 0 | 0 | 0 | 0 |
| TMEM70 | Q9BUB7-2 | 0 | 0 | 0 | 0 | 0 |
| TMEM9 | Q9P0T7 | 0 | 0 | 0 | 0 | 0 |
| TMLHE | Q9NVH6-2 | 0 | 0 | 0 | 0 | 0 |
| TMOD1 | P28289 | 0 | 0 | 0 | 0 | 0 |
| TMOD2 | Q9NZR1 | 0 | 86368.625 | 0 | 59958.465 | 0 |
| TMOD3 | Q9NYL9 | 420094.75 | 197082.09 | 347727.366 | 288615.396 | 0 |
| TMOD4 | Q9NZQ9 | 0 | 0 | 382870.03 | 0 | 424406.94 |
| TMPO | P42166 | 1539381.4 | 1482312.13 | 1330616.08 | 1548190.72 | 0 |
| TMPO | P42167 | 1558340.2 | 1559156.37 | 1333953.32 | 1629865.74 | 0 |
| TMPPE | Q6ZT21-2 | 0 | 0 | 0 | 0 | 0 |
| TMSB10 | P63313 | 53519 | 0 | 0 | 0 | 0 |
| TMSB15A | P0CG34 | 0 | 0 | 0 | 0 | 0 |
| TMSB4X | P62328 | 0 | 83387.04 | 99183.59 | 0 | 0 |
| TMTC3 | Q6ZXV5-2 | 0 | 0 | 37176.363 | 0 | 0 |
| TMUB1 | Q9BVT8 | 0 | 0 | 0 | 0 | 0 |
| TMUB2 | Q71RG4-2 | 0 | 0 | 0 | 0 | 0 |
| TMX1 | Q9H3N1 | 0 | 0 | 0 | 0 | 0 |
| TMX2 | Q9Y320 | 0 | 0 | 0 | 0 | 0 |
| TMX3 | Q96JJ7 | 0 | 0 | 0 | 0 | 0 |
| TMX4 | Q9H1E5 | 0 | 0 | 13102.001 | 0 | 0 |
| TNC | P24821-2 | 0 | 163309.47 | 112475.4 | 170031.86 | 0 |
| TNC | P24821 | 100169.49 | 173517.44 | 213700.605 | 197443.85 | 0 |
| TNC | P24821-4 | 100169.1 | 173482.29 | 214102.355 | 197443.38 | 0 |
| TNFAIP8 | O95379-2 | 0 | 151629.77 | 0 | 169242.73 | 0 |
| TNIK | Q9UKE5-3 | 0 | 49259.855 | 72490.21 | 0 | 0 |
| TNIP1 | Q15025-2 | 0 | 0 | 0 | 0 | 0 |
| TNKS1BP1 | Q9C0C2 | 0 | 0 | 0 | 103586.48 | 0 |
| TNMD | Q9H2S6-2 | 0 | 0 | 0 | 0 | 0 |

| Gene | ID | s1_11 | s1_12 | s1_13 | s1_14 | s1_15 |
|---|---|---|---|---|---|---|
| TNMD | Q9H2S6-3 | 0 | 0 | 0 | 0 | 0 |
| TNN | Q9UQP3 | 0 | 0 | 0 | 0 | 0 |
| TNNC1 | P63316 | 0 | 0 | 1892712.1 | 0 | 0 |
| TNNC2 | P02585 | 0 | 0 | 1204864.4 | 743420.85 | 533725.56 |
| TNNI1 | P19237 | 227219.05 | 117240.218 | 518845.046 | 218710.452 | 73258.9 |
| TNNI2 | P48788-2 | 20215.926 | 0 | 0 | 103941.72 | 0 |
| TNNT1 | P13805-2 | 42853.285 | 300818.72 | 2468589.2 | 410341.5 | 1729417.9 |
| TNNT2 | P45379-10 | 0 | 98743.76 | 138203.92 | 115052.88 | 0 |
| TNNT3 | P45378-2 | 432422.575 | 527552.8 | 1713230.6 | 734575.79 | 1498323.59 |
| TNNT3 | P45378-4 | 432472.434 | 527552.8 | 1713230.6 | 734574.905 | 1498322.92 |
| TNNT3 | P45378-5 | 376467.2 | 527552.8 | 1713230.6 | 635145.6 | 1421833.6 |
| TNNT3 | P45378-6 | 483371.07 | 527552.8 | 1713230.6 | 734576.18 | 1498323.9 |
| TNPO1 | Q92973-2 | 0 | 254610.39 | 467222.04 | 155179.5 | 0 |
| TNPO2 | O14787-2 | 0 | 169492.27 | 70067.945 | 138103.56 | 0 |
| TNPO3 | Q9Y5L0-3 | 0 | 75409.21 | 0 | 76859.82 | 0 |
| TNPO3 | Q9Y5L0-1 | 0 | 0 | 0 | 0 | 0 |
| TNRC6B | Q9UPQ9-1 | 0 | 0 | 0 | 0 | 0 |
| TNRC6C | Q9HCJ0-2 | 0 | 0 | 0 | 0 | 0 |
| TNS1 | Q9HBL0 | 0 | 0 | 0 | 0 | 0 |
| TNS2 | Q63HR2-4 | 0 | 20571.494 | 56156.91 | 0 | 0 |
| TNS2 | Q63HR2-2 | 0 | 0 | 0 | 0 | 0 |
| TNS3 | Q68CZ2 | 57708.395 | 303185.68 | 253868.21 | 406739.77 | 0 |
| TNXB | P22105-1 | 0 | 0 | 0 | 0 | 0 |
| TOLLIP | Q9H0E2 | 0 | 121845.32 | 0 | 83240.05 | 0 |
| TOM1 | O60784 | 0 | 143251.2 | 0 | 133950.33 | 0 |
| TOM1 | O60784-2 | 0 | 0 | 0 | 0 | 0 |
| TOM1L2 | Q6ZVM7-3 | 0 | 0 | 0 | 0 | 0 |
| TOMM20 | Q15388 | 0 | 0 | 0 | 0 | 0 |
| TOMM22 | Q9NS69 | 89465.82 | 226718.645 | 318484 | 405019.008 | 0 |
| TOMM34 | Q15785 | 674249.8 | 231345.55 | 297981.027 | 269641.03 | 0 |
| TOMM40 | O96008-2 | 0 | 117595.95 | 0 | 177427.97 | 0 |
| TOMM40 | O96008 | 53713.96 | 108496.39 | 190110.293 | 150515.76 | 0 |
| TOMM40L | Q969M1-2 | 0 | 0 | 0 | 0 | 0 |
| TOMM6 | Q96B49 | 0 | 77864.36 | 117779.734 | 0 | 0 |
| TOMM7 | Q9P0U1 | 0 | 0 | 0 | 0 | 0 |
| TOMM70 | O94826 | 42974.562 | 232444.02 | 264480.43 | 344847.902 | 0 |
| TONSL | Q96HA7-2 | 0 | 0 | 0 | 0 | 0 |
| TOP1 | P11387 | 375227.7 | 210064.08 | 539651.823 | 222323.483 | 0 |
| TOP2A | P11388-2 | 0 | 158451.7 | 0 | 180998.39 | 0 |
| TOP2B | Q02880-2 | 524699.26 | 578736.734 | 900978.85 | 531920.17 | 0 |
| TOR1AIP1 | Q5JTV8-3 | 0 | 0 | 45197.57 | 55133.215 | 0 |
| TOR1AIP2 | Q8NFQ8 | 0 | 0 | 0 | 0 | 0 |
| TOR1B | O14657 | 0 | 0 | 0 | 0 | 0 |

| Gene | ID | s1_11 | s1_12 | s1_13 | s1_14 | s1_15 |
|---|---|---|---|---|---|---|
| TOX4 | O94842-2 | 0 | 24556.645 | 0 | 0 | 0 |
| TP53BP1 | Q12888-2 | 478870.08 | 258407.916 | 576654.404 | 350736.859 | 0 |
| TP53BP2 | Q13625-2 | 0 | 0 | 0 | 0 | 0 |
| TP53I3 | Q53FA7 | 0 | 291362.497 | 44382.223 | 436589.38 | 0 |
| TP53RK | Q96S44 | 0 | 0 | 0 | 0 | 0 |
| TPBG | Q13641 | 0 | 0 | 0 | 0 | 0 |
| TPD52 | P55327-2 | 0 | 0 | 0 | 0 | 0 |
| TPD52L1 | Q16890-5 | 0 | 0 | 0 | 0 | 0 |
| TPD52L1 | Q16890-2 | 0 | 0 | 0 | 0 | 0 |
| TPD52L2 | O43399-2 | 972482.565 | 218993.177 | 895071.49 | 231141.94 | 0 |
| TPI1 | P60174-1 | 12150381.56 | 6104945.52 | 13925489.35 | 7329321.49 | 0 |
| TPM1 | P09493 | 5092045.33 | 924309.436 | 4151240.98 | 1491629.27 | 0 |
| TPM1 | P09493-10 | 1604779.5 | 270226.56 | 1306065 | 435537.94 | 0 |
| TPM1 | P09493-5 | 1120807.34 | 272820.194 | 992381.4 | 708684.37 | 0 |
| TPM1 | P09493-6 | 3965331.2 | 853134.75 | 2915532.2 | 1400240 | 0 |
| TPM1 | P09493-9 | 1699249.064 | 358348.523 | 1390204.908 | 822322.32 | 0 |
| TPM1 | P09493-4 | 0 | 62535.918 | 60966.074 | 0 | 0 |
| TPM2 | P07951 | 1405303.59 | 710027.828 | 1565715.785 | 832128.676 | 381486.97 |
| TPM2 | P07951-2 | 2806190.9 | 739060.048 | 3229011.324 | 1243742.72 | 0 |
| TPM3 | P06753 | 4684821.27 | 1276254.706 | 3624189.74 | 1822753.966 | 0 |
| TPM3 | P06753-5 | 1717981.12 | 472373.284 | 1814023.99 | 943204.56 | 0 |
| TPM3 | P06753-6 | 3670890 | 1207107.78 | 3007457.85 | 1682343.9 | 0 |
| TPM4 | P67936 | 1988347.26 | 939341.752 | 2759164.586 | 1197651.85 | 0 |
| TPMT | P51580 | 0 | 0 | 0 | 0 | 0 |
| TPP1 | O14773-2 | 0 | 0 | 0 | 0 | 0 |
| TPP2 | P29144 | 291699.66 | 291701.968 | 522145.195 | 239209.53 | 0 |
| TPPP | O94811 | 0 | 0 | 0 | 0 | 0 |
| TPPP3 | Q9BW30 | 0 | 0 | 0 | 0 | 0 |
| TPR | P12270 | 616529.67 | 382992.243 | 506182.553 | 439160.994 | 0 |
| TPRG1L | Q5T0D9-2 | 0 | 0 | 0 | 0 | 0 |
| TPRKB | Q9Y3C4-3 | 199380.6 | 0 | 272627.8 | 0 | 0 |
| TPSB2 | P20231 | 0 | 0 | 0 | 0 | 0 |
| TPT1 | P13693 | 544650.86 | 521848.03 | 970212.8 | 439827.74 | 0 |
| TRA2A | Q13595-3 | 219152.25 | 124162.95 | 162327.62 | 252113.94 | 0 |
| TRA2A | Q13595-2 | 0 | 100546.18 | 82372.63 | 0 | 0 |
| TRA2B | P62995 | 981462.06 | 589576.56 | 871299.9 | 1125186.4 | 0 |
| TRA2B | P62995-3 | 1670587.1 | 754277.77 | 990514.85 | 853233.09 | 43455.04 |
| TRAF6 | Q9Y4K3 | 0 | 0 | 0 | 0 | 0 |
| TRAFD1 | O14545 | 0 | 0 | 0 | 0 | 0 |
| TRAM1 | Q15629-2 | 0 | 0 | 69563.73 | 0 | 0 |
| TRAM2 | Q15035 | 0 | 0 | 0 | 0 | 0 |
| TRAP1 | Q12931-2 | 2800898.2 | 389366.364 | 2257091.38 | 647899.81 | 0 |
| TRAPPC11 | Q7Z392-3 | 0 | 0 | 0 | 0 | 0 |

| Gene | ID | s1_11 | s1_12 | s1_13 | s1_14 | s1_15 |
|---|---|---|---|---|---|---|
| TRAPPC12 | Q8WVT3 | 0 | 0 | 0 | 0 | 0 |
| TRAPPC2 | P0DI81 | 0 | 0 | 0 | 0 | 0 |
| TRAPPC2L | Q9UL33-2 | 0 | 0 | 0 | 0 | 0 |
| TRAPPC3 | O43617 | 0 | 0 | 0 | 0 | 0 |
| TRAPPC4 | Q9Y296 | 0 | 0 | 0 | 0 | 0 |
| TRAPPC6B | Q86SZ2 | 0 | 68558.02 | 0 | 88770.49 | 0 |
| TRAPPC9 | Q96Q05-2 | 0 | 0 | 0 | 0 | 0 |
| TRDN | Q13061 | 48730.688 | 0 | 0 | 0 | 0 |
| TRERF1 | Q96PN7-4 | 0 | 0 | 0 | 0 | 0 |
| TREX2 | Q9BQ50-1 | 0 | 0 | 0 | 0 | 0 |
| TRIM16 | O95361 | 0 | 0 | 0 | 0 | 0 |
| TRIM2 | Q9C040-2 | 0 | 111274.514 | 210248.277 | 92638.86 | 0 |
| TRIM21 | P19474 | 0 | 0 | 0 | 0 | 0 |
| TRIM24 | O15164 | 0 | 0 | 0 | 0 | 0 |
| TRIM24 | O15164-2 | 41522.96 | 37332.535 | 0 | 0 | 0 |
| TRIM25 | Q14258 | 0 | 0 | 0 | 0 | 0 |
| TRIM26 | Q12899 | 0 | 0 | 0 | 0 | 0 |
| TRIM28 | Q13263 | 4524842.27 | 1665208.28 | 3571760.25 | 2107615.67 | 0 |
| TRIM29 | Q14134-2 | 0 | 0 | 0 | 0 | 0 |
| TRIM32 | Q13049 | 0 | 0 | 0 | 0 | 0 |
| TRIM33 | Q9UPN9-2 | 0 | 0 | 0 | 0 | 0 |
| TRIM33 | Q9UPN9 | 0 | 0 | 0 | 0 | 0 |
| TRIM54 | Q9BYV2 | 0 | 0 | 0 | 0 | 0 |
| TRIM54 | Q9BYV2-2 | 0 | 0 | 0 | 0 | 0 |
| TRIM55 | Q9BYV6-2 | 0 | 0 | 0 | 0 | 0 |
| TRIM58 | Q8NG06 | 0 | 0 | 0 | 0 | 0 |
| TRIM59 | Q8IWR1 | 0 | 0 | 0 | 0 | 0 |
| TRIM63 | Q969Q1 | 0 | 0 | 0 | 0 | 0 |
| TRIM65 | Q6PJ69 | 0 | 0 | 0 | 0 | 0 |
| TRIM72 | Q6ZMU5 | 43104.195 | 0 | 0 | 115078.54 | 0 |
| TRIO | O75962 | 0 | 103528.47 | 0 | 110879.54 | 0 |
| TRIO | O75962-2 | 0 | 0 | 0 | 0 | 0 |
| TRIOBP | Q9H2D6-2 | 0 | 0 | 0 | 0 | 0 |
| TRIOBP | Q9H2D6-3 | 0 | 0 | 0 | 0 | 0 |
| TRIP10 | Q15642 | 0 | 0 | 0 | 101467.32 | 0 |
| TRIP11 | Q15643-2 | 0 | 40806.484 | 52788.6 | 0 | 0 |
| TRIP12 | Q14669-2 | 0 | 80151.77 | 0 | 66715.19 | 0 |
| TRIP13 | Q15645 | 0 | 0 | 0 | 0 | 0 |
| TRIP4 | Q15650 | 0 | 0 | 0 | 0 | 0 |
| TRIP6 | Q15654 | 0 | 36342.234 | 35869.547 | 0 | 0 |
| TRIQK | Q629K1 | 0 | 0 | 0 | 0 | 0 |
| TRMT1 | Q9NXH9-2 | 0 | 65301.16 | 0 | 0 | 0 |
| TRMT10C | Q7L0Y3 | 0 | 0 | 0 | 436313.38 | 0 |

| Gene | ID | s1_11 | s1_12 | s1_13 | s1_14 | s1_15 |
|---|---|---|---|---|---|---|
| TRMT11 | Q7Z4G4-2 | 0 | 0 | 0 | 0 | 0 |
| TRMT112 | Q9UI30 | 0 | 0 | 0 | 0 | 0 |
| TRMT1L | Q7Z2T5 | 0 | 0 | 0 | 0 | 0 |
| TRMT5 | Q32P41 | 0 | 0 | 0 | 0 | 0 |
| TRMT6 | Q9UJA5 | 0 | 0 | 0 | 0 | 0 |
| TRMT61A | Q96FX7 | 0 | 0 | 0 | 0 | 0 |
| TRMT9B | Q9P272 | 0 | 0 | 0 | 0 | 0 |
| TRNT1 | Q96Q11-2 | 0 | 0 | 0 | 0 | 0 |
| TRO | Q12816-2 | 0 | 0 | 0 | 0 | 0 |
| TRPC7 | Q9HCX4-2 | 0 | 0 | 0 | 0 | 0 |
| TRPS1 | Q9UHF7-2 | 0 | 0 | 0 | 0 | 0 |
| TRPT1 | Q86TN4-2 | 0 | 0 | 0 | 0 | 0 |
| TRPV4 | Q9HBA0-2 | 0 | 0 | 0 | 0 | 0 |
| TRRAP | Q9Y4A5-2 | 0 | 103829.44 | 135091.78 | 0 | 0 |
| TSC1 | Q92574-2 | 0 | 0 | 0 | 0 | 0 |
| TSC2 | P49815-2 | 0 | 0 | 0 | 0 | 0 |
| TSC22D1 | Q15714 | 0 | 0 | 0 | 0 | 0 |
| TSC22D1 | Q15714-2 | 0 | 0 | 0 | 0 | 0 |
| TSC22D1 | Q15714-3 | 0 | 0 | 0 | 0 | 0 |
| TSC22D2 | O75157-2 | 0 | 0 | 0 | 0 | 0 |
| TSC22D3 | Q99576-3 | 0 | 0 | 0 | 0 | 0 |
| TSC22D4 | Q9Y3Q8 | 0 | 0 | 0 | 0 | 0 |
| TSFM | P43897 | 0 | 0 | 243237.86 | 0 | 0 |
| TSG101 | Q99816 | 0 | 0 | 0 | 33233.65 | 0 |
| TSN | Q15631 | 0 | 177777.06 | 367249.086 | 280471.123 | 0 |
| TSNAX | Q99598 | 556805.25 | 454761.08 | 335593.53 | 309786.28 | 0 |
| TSPAN14 | Q8NG11-2 | 0 | 0 | 0 | 0 | 0 |
| TSPAN18 | Q96SJ8 | 0 | 0 | 0 | 0 | 0 |
| TSPAN33 | Q86UF1 | 0 | 0 | 0 | 0 | 0 |
| TSPAN4 | O14817 | 0 | 0 | 0 | 0 | 0 |
| TSPAN6 | O43657 | 0 | 0 | 0 | 0 | 0 |
| TSPO | P30536 | 0 | 0 | 0 | 0 | 0 |
| TSPYL5 | Q86VY4 | 0 | 173047.31 | 0 | 204851.48 | 0 |
| TSR1 | Q2NL82 | 0 | 81474.586 | 0 | 80944.39 | 0 |
| TST | Q16762 | 0 | 0 | 0 | 0 | 0 |
| TSTA3 | Q13630 | 0 | 134418.2 | 0 | 0 | 0 |
| TSTD1 | Q8NFU3-3 | 0 | 0 | 0 | 0 | 0 |
| TTC1 | Q99614 | 0 | 132699.53 | 0 | 121092.27 | 0 |
| TTC14 | Q96N46 | 0 | 0 | 0 | 0 | 0 |
| TTC17 | Q96AE7-2 | 0 | 0 | 0 | 0 | 0 |
| TTC30B | Q8N4P2 | 0 | 0 | 0 | 0 | 0 |
| TTC37 | Q6PGP7 | 0 | 0 | 15470.32 | 83568.69 | 0 |
| TTC38 | Q5R3I4 | 0 | 86128.08 | 0 | 0 | 0 |

| Gene | ID | s1_11 | s1_12 | s1_13 | s1_14 | s1_15 |
|---|---|---|---|---|---|---|
| TTC5 | Q8N0Z6 | 0 | 0 | 0 | 0 | 0 |
| TTC9C | Q8N5M4 | 0 | 0 | 0 | 0 | 0 |
| TTLL12 | Q14166 | 0 | 202369.08 | 278585.12 | 261536.95 | 0 |
| TTN | Q8WZ42-12 | 1157410.69 | 492808.88 | 1397956.37 | 536623.61 | 2817949.42 |
| TTN | Q8WZ42-13 | 1157594.45 | 492808.88 | 1372380.25 | 531375.66 | 2760426.34 |
| TTN | Q8WZ42-6 | 704545.86 | 302130.27 | 1268069.63 | 279081.81 | 486214.43 |
| TTN | Q8WZ42-10 | 243907.33 | 146640.88 | 141797.77 | 146147.95 | 453443.25 |
| TTN | Q8WZ42-8 | 1157130.05 | 492808.88 | 454893.67 | 346024.64 | 725220.44 |
| TTR | P02766 | 0 | 162223.457 | 337231.655 | 151316.25 | 0 |
| TTYH3 | Q9C0H2-2 | 0 | 0 | 0 | 0 | 0 |
| TUBA1A | Q71U36 | 21985582.67 | 11930473.8 | 32667758.3 | 20373297.9 | 273709.726 |
| TUBA1B | P68363 | 19723099.87 | 10523589 | 24124657.2 | 17963826.1 | 274901.49 |
| TUBA1C | Q9BQE3 | 21260521.78 | 10467812.3 | 30741774.6 | 17386693.9 | 248943.18 |
| TUBA3C | P0DPH7 | 10502126 | 5070343 | 16820268 | 9066659 | 0 |
| TUBA3E | Q6PEY2 | 1369337.4 | 1672993.5 | 1453726.8 | 2022942.8 | 158658.83 |
| TUBA4A | P68366 | 9554274.5 | 5173242.3 | 12486368.1 | 8185918.5 | 200810.67 |
| TUBA4A | P68366-2 | 70306.164 | 187699.75 | 651658.8 | 690263.06 | 74087.445 |
| TUBA8 | Q9NY65 | 7907149.568 | 4729805.28 | 11193232.06 | 7694136.65 | 198030.82 |
| TUBB | P07437 | 7124173.62 | 7891774.62 | 12817611.6 | 10136176.4 | 194506.466 |
| TUBB1 | Q9H4B7 | 109977.45 | 136084.126 | 977784.66 | 315077.09 | 0 |
| TUBB2A | Q13885 | 6369720.59 | 7167413.7 | 12489408.8 | 10087248.4 | 152001.47 |
| TUBB2B | Q9BVA1 | 6406420.59 | 6981128.48 | 11722437.1 | 9568429.3 | 152064.7 |
| TUBB3 | Q13509 | 6144099.14 | 5097083.13 | 11598101.12 | 9667211.3 | 79755.83 |
| TUBB4A | P04350 | 5857892.6 | 3716083.8 | 8100363.3 | 5078354.75 | 118084.5 |
| TUBB4B | P68371 | 5717896.475 | 5207069.12 | 9222895 | 7138601.2 | 120074.35 |
| TUBB6 | Q9BUF5 | 2268033.2 | 948493.47 | 4647585.56 | 2609656.05 | 0 |
| TUBB8 | Q3ZCM7 | 2604037.224 | 1767089.74 | 4789358.54 | 2830841.25 | 83313.086 |
| TUBB8B | A6NNZ2 | 1373492.6 | 1038716.9 | 4349140.5 | 1366349 | 0 |
| TUBG1 | P23258 | 0 | 243662.626 | 329734.8 | 216127.086 | 0 |
| TUBGCP2 | Q9BSJ2-4 | 0 | 85321.01 | 15476.378 | 65778.72 | 0 |
| TUBGCP3 | Q96CW5-2 | 0 | 0 | 34164.25 | 106640.576 | 0 |
| TUBGCP5 | Q96RT8-2 | 0 | 0 | 0 | 0 | 0 |
| TUBGCP6 | Q96RT7-2 | 0 | 0 | 0 | 0 | 0 |
| TUFM | P49411 | 1042593.27 | 434101.927 | 1028718.396 | 613574.313 | 0 |
| TUSC3 | Q13454-2 | 0 | 0 | 0 | 0 | 0 |
| TUT1 | Q9H6E5 | 0 | 0 | 0 | 0 | 0 |
| TUT4 | Q5TAX3 | 0 | 0 | 0 | 0 | 0 |
| TWF1 | Q12792 | 0 | 103966.96 | 0 | 68321.2 | 0 |
| TWF1 | Q12792-4 | 0 | 0 | 0 | 0 | 0 |
| TWF2 | Q6IBS0 | 585696.983 | 218841.698 | 496094.278 | 302919.587 | 0 |
| TWIST1 | Q15672 | 0 | 0 | 0 | 0 | 0 |
| TXLNA | P40222 | 0 | 41125.53 | 0 | 41821.895 | 0 |
| TXLNB | Q8N3L3 | 0 | 0 | 0 | 0 | 0 |

| Gene | ID | s1_11 | s1_12 | s1_13 | s1_14 | s1_15 |
|---|---|---|---|---|---|---|
| TXN | P10599 | 0 | 361808.7 | 1089375.6 | 0 | 0 |
| TXN2 | Q99757 | 601621.2 | 193756.84 | 0 | 200967.77 | 0 |
| TXNDC12 | O95881 | 0 | 123565.32 | 297578.7 | 166254.66 | 0 |
| TXNDC15 | Q96J42-2 | 0 | 0 | 0 | 0 | 0 |
| TXNDC17 | Q9BRA2 | 1045676.6 | 251931.507 | 558643.8 | 317396.94 | 0 |
| TXNDC5 | Q8NBS9 | 569630.06 | 401342.6 | 546405.06 | 574209.7 | 0 |
| TXNDC5 | Q8NBS9-2 | 81731.56 | 60593.152 | 69054.09 | 126849.855 | 0 |
| TXNL1 | O43396 | 620342.91 | 470115.946 | 400120.27 | 556295.213 | 0 |
| TXNL4A | P83876 | 0 | 0 | 0 | 0 | 0 |
| TXNRD1 | Q16881-2 | 815034.44 | 508651.7 | 379800.75 | 472373.47 | 0 |
| TXNRD1 | Q16881 | 61653.38 | 99510.33 | 102255.92 | 88992.57 | 0 |
| TXNRD2 | Q9NNW7-2 | 0 | 0 | 0 | 0 | 0 |
| TYMP | P19971 | 0 | 0 | 0 | 0 | 0 |
| TYMS | P04818 | 0 | 0 | 0 | 0 | 0 |
| U2AF1L4 | Q8WU68-3 | 228418.25 | 127887.43 | 136710.23 | 188218.22 | 0 |
| U2AF1L5 | P0DN76 | 1254384.22 | 425844.83 | 1173360.28 | 530986.27 | 0 |
| U2AF2 | P26368-2 | 1889360 | 1586206.57 | 1666507.71 | 1564156.52 | 0 |
| U2SURP | O15042-2 | 55855.105 | 111412.67 | 368230.001 | 93392.491 | 0 |
| UACA | Q9BZF9-2 | 0 | 0 | 0 | 0 | 0 |
| UAP1 | Q16222 | 0 | 157739.39 | 0 | 146751.89 | 0 |
| UBA1 | P22314-2 | 1095752.5 | 1733905.1 | 1779211.66 | 1870431.416 | 0 |
| UBA1 | P22314 | 74840.48 | 175589.47 | 153768.3 | 100652.195 | 0 |
| UBA2 | Q9UBT2 | 616628.25 | 492841.77 | 593821.968 | 472715.205 | 0 |
| UBA3 | Q8TBC4-2 | 246301.95 | 334978.53 | 168409 | 295743.94 | 0 |
| UBA5 | Q9GZZ9 | 105805.516 | 234888.08 | 0 | 185333.56 | 0 |
| UBA5 | Q9GZZ9-2 | 0 | 0 | 0 | 0 | 0 |
| UBA6 | A0AVT1 | 0 | 295864.22 | 449509.84 | 290466.94 | 0 |
| UBA6 | A0AVT1-2 | 0 | 0 | 0 | 0 | 0 |
| UBAC1 | Q9BSL1 | 0 | 0 | 0 | 0 | 0 |
| UBAC2 | Q8NBM4 | 0 | 0 | 39696.836 | 0 | 0 |
| UBAP1 | Q9NZ09-2 | 0 | 0 | 0 | 0 | 0 |
| UBAP2 | Q5T6F2 | 56107.94 | 43828.4 | 47260.848 | 0 | 0 |
| UBAP2 | Q5T6F2-2 | 0 | 0 | 0 | 0 | 0 |
| UBAP2L | Q14157-1 | 472819.08 | 691580.294 | 364118.73 | 246914.78 | 0 |
| UBAP2L | Q14157-5 | 99801.3 | 86802.27 | 80713.445 | 43896.984 | 0 |
| UBASH3B | Q8TF42 | 0 | 0 | 0 | 0 | 0 |
| UBE2A | P49459 | 181386 | 126656.42 | 0 | 109296.69 | 0 |
| UBE2B | P63146 | 0 | 66737.16 | 0 | 0 | 0 |
| UBE2C | O00762 | 0 | 0 | 0 | 0 | 0 |
| UBE2D1 | P51668 | 0 | 0 | 0 | 0 | 0 |
| UBE2D3 | P61077-2 | 291629.8 | 587946.813 | 566941.818 | 443798.7 | 0 |
| UBE2D4 | Q9Y2X8 | 291867.38 | 544615.2 | 498219.56 | 454149.56 | 0 |
| UBE2E1 | P51965 | 0 | 0 | 0 | 0 | 0 |

| Gene | ID | s1_11 | s1_12 | s1_13 | s1_14 | s1_15 |
|---|---|---|---|---|---|---|
| UBE2E3 | Q969T4 | 0 | 0 | 0 | 0 | 0 |
| UBE2G1 | P62253 | 0 | 101658.555 | 0 | 0 | 0 |
| UBE2G2 | P60604-2 | 0 | 0 | 46382.266 | 0 | 0 |
| UBE2H | P62256-2 | 0 | 0 | 0 | 0 | 0 |
| UBE2I | P63279 | 0 | 257824.89 | 0 | 193312.61 | 0 |
| UBE2K | P61086 | 0 | 0 | 0 | 0 | 0 |
| UBE2L3 | P68036-3 | 820755 | 493671.094 | 795842.95 | 534437.94 | 0 |
| UBE2L5 | A0A1B0GUS4 | 0 | 447549.75 | 0 | 450138.5 | 0 |
| UBE2L6 | O14933-2 | 0 | 90764.52 | 0 | 80045.89 | 0 |
| UBE2M | P61081 | 0 | 143955.19 | 0 | 0 | 0 |
| UBE2N | P61088 | 3148013.875 | 844879.996 | 2365530.13 | 1357265.33 | 0 |
| UBE2O | Q9C0C9 | 0 | 101411.484 | 0 | 88136.8 | 0 |
| UBE2Q1 | Q7Z7E8 | 0 | 0 | 0 | 0 | 0 |
| UBE2R2 | Q712K3 | 0 | 0 | 0 | 0 | 0 |
| UBE2S | Q16763 | 0 | 0 | 0 | 0 | 0 |
| UBE2V1 | Q13404-1 | 0 | 192308.825 | 0 | 0 | 0 |
| UBE2V2 | Q15819 | 0 | 187902.51 | 0 | 0 | 0 |
| UBE2Z | Q9H832-2 | 0 | 71704.87 | 0 | 0 | 0 |
| UBE3A | Q05086-3 | 0 | 89533.1 | 0 | 81985.81 | 0 |
| UBE3A | Q05086 | 0 | 0 | 0 | 0 | 0 |
| UBE3A | Q05086-2 | 0 | 0 | 0 | 0 | 0 |
| UBE3C | Q15386 | 0 | 0 | 0 | 0 | 0 |
| UBE4A | Q14139-2 | 0 | 71882.92 | 0 | 0 | 0 |
| UBE4B | O95155-2 | 0 | 0 | 0 | 0 | 0 |
| UBFD1 | O14562 | 954570.75 | 607407.91 | 460044.03 | 623321.06 | 0 |
| UBL4A | P11441 | 0 | 0 | 0 | 0 | 0 |
| UBL5 | Q9BZL1 | 0 | 0 | 0 | 0 | 0 |
| UBL7 | Q96S82 | 0 | 127636.47 | 0 | 0 | 0 |
| UBLCP1 | Q8WVY7 | 0 | 351706.9 | 0 | 242613.3 | 0 |
| UBP1 | Q9NZI7-4 | 0 | 0 | 148089.58 | 0 | 0 |
| UBQLN1 | Q9UMX0 | 770724.43 | 810472.49 | 492541.69 | 690617.52 | 0 |
| UBQLN2 | Q9UHD9 | 848388.2 | 673510.55 | 652368.16 | 593883.39 | 0 |
| UBQLN4 | Q9NRR5 | 586971.28 | 1129369.26 | 528938.19 | 787969.77 | 0 |
| UBR1 | Q8IWV7 | 0 | 0 | 0 | 0 | 0 |
| UBR3 | Q6ZT12-4 | 0 | 0 | 0 | 0 | 0 |
| UBR4 | Q5T4S7-2 | 0 | 100776.414 | 16622.531 | 114647.793 | 0 |
| UBR5 | O95071-2 | 0 | 0 | 0 | 0 | 0 |
| UBR7 | Q8N806 | 0 | 0 | 0 | 0 | 0 |
| UBTD2 | Q8WUN7 | 0 | 214740.28 | 0 | 182454.84 | 0 |
| UBTF | P17480-2 | 569399.08 | 199680.31 | 473095.44 | 412947.036 | 0 |
| UBXN1 | Q04323 | 137291.1 | 276208.38 | 120830.27 | 152521.78 | 0 |
| UBXN1 | Q04323-2 | 0 | 39668.188 | 55744.797 | 0 | 0 |
| UBXN4 | Q92575 | 0 | 0 | 0 | 97201.9 | 0 |

| Gene | ID | s1_11 | s1_12 | s1_13 | s1_14 | s1_15 |
|---|---|---|---|---|---|---|
| UBXN6 | Q9BZV1-2 | 0 | 165743.64 | 0 | 114230.695 | 0 |
| UBXN7 | O94888 | 430373.47 | 178859.4 | 276867.75 | 0 | 0 |
| UCHL1 | P09936 | 269566.716 | 561284 | 214296.494 | 59033.55 | 0 |
| UCHL3 | P15374 | 0 | 0 | 0 | 0 | 0 |
| UCHL5 | Q9Y5K5-2 | 0 | 0 | 0 | 0 | 0 |
| UFC1 | Q9Y3C8 | 0 | 0 | 0 | 0 | 0 |
| UFD1 | Q92890-1 | 0 | 120411.97 | 0 | 0 | 0 |
| UFL1 | O94874 | 0 | 91089.69 | 143694.75 | 102393.35 | 0 |
| UFL1 | O94874-2 | 0 | 36299.043 | 38321.586 | 0 | 0 |
| UFM1 | P61960 | 512414.353 | 816969.36 | 1034628.51 | 573159.92 | 0 |
| UFM1 | P61960-2 | 0 | 0 | 0 | 0 | 0 |
| UFSP2 | Q9NUQ7 | 0 | 0 | 0 | 53919.94 | 0 |
| UGDH | O60701 | 1180050.9 | 787449.03 | 1573087.74 | 1072925.575 | 0 |
| UGGT1 | Q9NYU2-2 | 230518.88 | 230149.38 | 332222.86 | 239162.935 | 0 |
| UGP2 | Q16851 | 272598.25 | 417278.818 | 556978.42 | 510622 | 0 |
| UGP2 | Q16851-2 | 0 | 0 | 0 | 0 | 0 |
| UGT2B15 | P54855 | 0 | 0 | 0 | 0 | 0 |
| UHRF1 | Q96T88-2 | 0 | 189155.582 | 0 | 0 | 0 |
| UHRF2 | Q96PU4 | 0 | 0 | 0 | 0 | 0 |
| ULBP3 | Q9BZM4 | 0 | 0 | 0 | 0 | 0 |
| UMOD | P07911-2 | 0 | 0 | 0 | 0 | 0 |
| UMPS | P11172 | 189640.58 | 102256.55 | 0 | 89165.75 | 0 |
| UMPS | P11172-2 | 0 | 0 | 0 | 0 | 0 |
| UNC119 | Q13432-2 | 0 | 0 | 0 | 0 | 0 |
| UNC119B | A6NIH7 | 249230.52 | 0 | 0 | 0 | 0 |
| UNC45A | Q9H3U1-2 | 0 | 115110.26 | 0 | 0 | 0 |
| UNC45B | Q8IWX7 | 0 | 105218.85 | 0 | 102670.39 | 0 |
| UNC45B | Q8IWX7-3 | 0 | 0 | 0 | 0 | 0 |
| UNC45B | Q8IWX7-2 | 0 | 0 | 0 | 0 | 0 |
| UNK | Q9C0B0 | 26342.795 | 0 | 0 | 0 | 0 |
| UPF1 | Q92900-2 | 61116.85 | 273914.698 | 449004.733 | 321937.535 | 0 |
| UPF2 | Q9HAU5 | 0 | 0 | 0 | 0 | 0 |
| UPK1B | O75841 | 0 | 0 | 0 | 0 | 0 |
| UQCC2 | Q9BRT2 | 0 | 0 | 0 | 0 | 0 |
| UQCC3 | Q6UW78 | 0 | 0 | 0 | 0 | 0 |
| UQCR10 | Q9UDW1 | 0 | 0 | 0 | 0 | 0 |
| UQCR11 | O14957 | 0 | 0 | 0 | 0 | 0 |
| UQCRB | P14927 | 58120.742 | 105642.762 | 102400.731 | 57167.074 | 53535.047 |
| UQCRC1 | P31930 | 974901.12 | 571469.06 | 761270.122 | 616671.428 | 136413.78 |
| UQCRC2 | P22695 | 879736.28 | 335360.734 | 659083.795 | 617990.203 | 196447.53 |
| UQCRFS1 | P47985 | 626595.85 | 433725.57 | 534367.997 | 590569.977 | 154801.2 |
| UQCRFS1P1 | P0C7P4 | 407264.9 | 460198.22 | 443056.47 | 708449.06 | 114574.16 |
| UQCRH | P07919 | 126755.484 | 46052.4 | 0 | 87072.141 | 0 |

| Gene | ID | s1_11 | s1_12 | s1_13 | s1_14 | s1_15 |
|---|---|---|---|---|---|---|
| UQCRQ | O14949 | 0 | 0 | 0 | 0 | 0 |
| URI1 | O94763-2 | 0 | 0 | 0 | 0 | 0 |
| URM1 | Q9BTM9-2 | 0 | 0 | 0 | 0 | 0 |
| UROD | P06132 | 0 | 208808.95 | 167026.28 | 177105.95 | 0 |
| UROS | P10746 | 0 | 0 | 0 | 0 | 0 |
| USE1 | Q9NZ43-2 | 0 | 0 | 0 | 0 | 0 |
| USF1 | P22415 | 0 | 366917.66 | 0 | 320728.62 | 0 |
| USF1 | P22415-2 | 0 | 0 | 0 | 0 | 0 |
| USO1 | O60763 | 0 | 92907.12 | 246115.486 | 114051.414 | 0 |
| USO1 | O60763-2 | 0 | 79589.75 | 170694.12 | 86503.35 | 0 |
| USP10 | Q14694-2 | 0 | 262918.523 | 186211.02 | 176393.83 | 0 |
| USP11 | P51784 | 0 | 0 | 0 | 0 | 0 |
| USP13 | Q92995-2 | 0 | 0 | 0 | 0 | 0 |
| USP13 | Q92995 | 0 | 0 | 0 | 0 | 0 |
| USP14 | P54578 | 401821.9 | 191876.35 | 501305.372 | 134820.61 | 0 |
| USP15 | Q9Y4E8-2 | 0 | 134384.97 | 0 | 0 | 0 |
| USP19 | O94966-2 | 0 | 0 | 0 | 0 | 0 |
| USP2 | O75604 | 0 | 0 | 0 | 0 | 0 |
| USP22 | Q9UPT9-2 | 0 | 0 | 0 | 0 | 0 |
| USP24 | Q9UPU5 | 0 | 64276.156 | 0 | 0 | 0 |
| USP28 | Q96RU2-2 | 0 | 0 | 0 | 0 | 0 |
| USP3 | Q9Y6I4-2 | 0 | 0 | 0 | 0 | 0 |
| USP39 | Q53GS9-2 | 198866.58 | 190829.42 | 271455.03 | 209610.58 | 0 |
| USP4 | Q13107-2 | 0 | 0 | 0 | 0 | 0 |
| USP40 | Q9NVE5-3 | 0 | 0 | 0 | 0 | 0 |
| USP46 | P62068-3 | 0 | 86031.15 | 0 | 79152.51 | 0 |
| USP47 | Q96K76 | 0 | 220177.34 | 0 | 227247.17 | 0 |
| USP47 | Q96K76-2 | 0 | 0 | 0 | 0 | 0 |
| USP48 | Q86UV5 | 0 | 104758.305 | 0 | 100703.43 | 0 |
| USP5 | P45974-2 | 661804.887 | 369141.682 | 711537.174 | 500958.235 | 0 |
| USP7 | Q93009-3 | 0 | 379751.64 | 240460.3 | 371667.65 | 0 |
| USP9X | Q93008-1 | 0 | 0 | 19290.559 | 0 | 0 |
| USP9Y | O00507 | 0 | 0 | 0 | 0 | 0 |
| UTP11 | Q9Y3A2 | 0 | 0 | 0 | 0 | 0 |
| UTP14A | Q9BVJ6-3 | 0 | 0 | 0 | 58370.81 | 0 |
| UTP14C | Q5TAP6 | 0 | 0 | 0 | 0 | 0 |
| UTP15 | Q8TED0-3 | 0 | 0 | 0 | 0 | 0 |
| UTP20 | O75691 | 0 | 0 | 0 | 0 | 0 |
| UTP23 | Q9BRU9-2 | 0 | 0 | 0 | 0 | 0 |
| UTP3 | Q9NQZ2 | 0 | 0 | 0 | 0 | 0 |
| UTP4 | Q969X6 | 0 | 33032.156 | 33399.88 | 0 | 0 |
| UTP6 | Q9NYH9 | 0 | 0 | 0 | 0 | 0 |
| UTRN | P46939-2 | 0 | 120870.147 | 111032.05 | 126587.871 | 0 |

| Gene | ID | s1_11 | s1_12 | s1_13 | s1_14 | s1_15 |
|---|---|---|---|---|---|---|
| VAC14 | Q08AM6 | 0 | 0 | 25156.648 | 14699.489 | 0 |
| VAMP2 | P63027 | 0 | 68859.93 | 32389.824 | 75581.57 | 0 |
| VAMP3 | Q15836 | 0 | 0 | 0 | 0 | 0 |
| VAMP5 | O95183 | 0 | 0 | 0 | 0 | 0 |
| VAMP7 | P51809 | 0 | 0 | 0 | 0 | 0 |
| VAMP7 | P51809-3 | 0 | 0 | 0 | 0 | 0 |
| VANGL1 | Q8TAA9-2 | 0 | 0 | 0 | 0 | 0 |
| VAPA | Q9P0L0 | 0 | 245888.22 | 0 | 232265.34 | 0 |
| VAPA | Q9P0L0-2 | 38106.543 | 36086.816 | 81830.254 | 0 | 0 |
| VAPB | O95292 | 38263.43 | 0 | 51039.152 | 0 | 0 |
| VARS1 | P26640 | 242088.23 | 166009.56 | 350336.848 | 152849.72 | 0 |
| VASN | Q6EMK4 | 0 | 0 | 248700.58 | 0 | 0 |
| VASP | P50552 | 0 | 0 | 0 | 0 | 0 |
| VAT1 | Q99536 | 0 | 544632.75 | 508806.16 | 548921.75 | 0 |
| VAT1L | Q9HCJ6 | 0 | 0 | 0 | 0 | 0 |
| VAV2 | P52735-2 | 0 | 0 | 0 | 0 | 0 |
| VBP1 | P61758 | 294435.44 | 421395.66 | 168801.17 | 380079.1 | 0 |
| VCAN | P13611 | 2457900.8 | 1031236.535 | 2316723.6 | 1705406.404 | 0 |
| VCL | P18206-2 | 353632.148 | 351008.297 | 636700.72 | 607584.198 | 0 |
| VCP | P55072 | 2528450.23 | 1560083.875 | 2258250.46 | 1727731.09 | 0 |
| VDAC1 | P21796 | 2027008 | 996108.29 | 1717993.86 | 1453336.12 | 693372.71 |
| VDAC2 | P45880-1 | 787359.7 | 113019.055 | 508571.2 | 240730.8 | 0 |
| VDAC2 | P45880 | 357330.73 | 411553.35 | 564595.57 | 240251.68 | 216198.81 |
| VDAC3 | Q9Y277 | 614609.85 | 488157.46 | 921413.47 | 639851.51 | 250349.645 |
| VDAC3 | Q9Y277-2 | 615553.25 | 478060.96 | 914415.15 | 624145.03 | 271840.325 |
| VEZF1 | Q14119 | 0 | 0 | 0 | 0 | 0 |
| VEZT | Q9HBM0-2 | 0 | 0 | 0 | 0 | 0 |
| VIM | P08670 | 6007224.824 | 2952392.66 | 12124036.7 | 15011179.3 | 253318.28 |
| VIRMA | Q69YN4-3 | 0 | 0 | 0 | 0 | 0 |
| VKORC1 | Q9BQB6-2 | 0 | 0 | 0 | 0 | 0 |
| VKORC1L1 | Q8N0U8 | 0 | 0 | 49784.562 | 0 | 0 |
| VLDLR | P98155-2 | 0 | 0 | 0 | 0 | 0 |
| VLDLR | P98155 | 0 | 0 | 0 | 0 | 0 |
| VMA21 | Q3ZAQ7 | 0 | 0 | 0 | 0 | 0 |
| VMP1 | Q96GC9-2 | 0 | 0 | 0 | 0 | 0 |
| VPS13A | Q96RL7-2 | 0 | 0 | 0 | 0 | 0 |
| VPS13C | Q709C8-2 | 0 | 0 | 0 | 0 | 0 |
| VPS13D | Q5THJ4-2 | 0 | 0 | 0 | 0 | 0 |
| VPS16 | Q9H269-2 | 0 | 0 | 0 | 0 | 0 |
| VPS25 | Q9BRG1 | 0 | 79395.88 | 0 | 57747.61 | 0 |
| VPS26A | O75436 | 0 | 177810.05 | 0 | 142692.03 | 0 |
| VPS26B | Q4G0F5 | 0 | 0 | 0 | 0 | 0 |
| VPS26C | O14972-2 | 0 | 0 | 0 | 0 | 0 |

| Gene | ID | s1_11 | s1_12 | s1_13 | s1_14 | s1_15 |
| --- | --- | --- | --- | --- | --- | --- |
| VPS28 | Q9UK41 | 376122.8 | 157094.84 | 46216.34 | 155582.78 | 0 |
| VPS29 | Q9UBQ0 | 0 | 59104.094 | 0 | 74093.52 | 0 |
| VPS33A | Q96AX1 | 0 | 0 | 0 | 0 | 0 |
| VPS33B | Q9H267-2 | 0 | 0 | 0 | 0 | 0 |
| VPS35 | Q96QK1 | 276751.88 | 481450.94 | 452808.71 | 532314.983 | 0 |
| VPS35L | Q7Z3J2 | 0 | 61232.29 | 0 | 0 | 0 |
| VPS37A | Q8NEZ2-2 | 0 | 0 | 0 | 0 | 0 |
| VPS37B | Q9H9H4 | 0 | 0 | 0 | 0 | 0 |
| VPS37C | A5D8V6 | 0 | 0 | 0 | 0 | 0 |
| VPS39 | Q96JC1-2 | 0 | 0 | 0 | 0 | 0 |
| VPS41 | P49754-2 | 0 | 0 | 0 | 0 | 0 |
| VPS45 | Q9NRW7 | 0 | 0 | 0 | 0 | 0 |
| VPS4A | Q9UN37 | 0 | 101530.75 | 0 | 102795.125 | 0 |
| VPS4B | O75351 | 203419.6 | 152729.54 | 537034.286 | 123086.97 | 0 |
| VPS50 | Q96JG6 | 0 | 0 | 0 | 0 | 0 |
| VPS50 | Q96JG6-3 | 0 | 0 | 0 | 0 | 0 |
| VPS51 | Q9UID3 | 0 | 0 | 0 | 0 | 0 |
| VPS52 | Q8N1B4 | 0 | 0 | 0 | 0 | 0 |
| VPS53 | Q5VIR6-4 | 0 | 0 | 0 | 0 | 0 |
| VRK1 | Q99986 | 0 | 68487.96 | 0 | 0 | 0 |
| VSIG4 | Q9Y279-3 | 0 | 0 | 0 | 0 | 0 |
| VSIG8 | P0DPA2 | 0 | 0 | 0 | 0 | 0 |
| VTA1 | Q9NP79 | 1024253.75 | 189527.824 | 1050178.24 | 356999.606 | 0 |
| VTI1A | Q96AJ9-1 | 0 | 0 | 0 | 0 | 0 |
| VTI1B | Q9UEU0-2 | 0 | 0 | 0 | 0 | 0 |
| VTN | P04004 | 0 | 0 | 0 | 0 | 0 |
| VWA1 | Q6PCB0 | 0 | 0 | 54187.574 | 0 | 0 |
| VWA2 | Q5GFL6-2 | 0 | 0 | 0 | 0 | 0 |
| VWA5A | O00534 | 0 | 90318.48 | 0 | 78918.33 | 0 |
| VWA8 | A3KMH1-3 | 0 | 0 | 0 | 0 | 0 |
| VWF | P04275 | 0 | 0 | 0 | 0 | 0 |
| WAC | Q9BTA9-2 | 0 | 0 | 0 | 0 | 0 |
| WARS1 | P23381 | 491109.22 | 182486.8 | 378728.34 | 255027.97 | 0 |
| WARS1 | P23381-2 | 0 | 34914.953 | 39266.516 | 38940.914 | 0 |
| WARS2 | Q9UGM6 | 0 | 0 | 0 | 0 | 0 |
| WASF2 | Q9Y6W5 | 0 | 127983.17 | 101210.55 | 123572.266 | 0 |
| WASF2 | Q9Y6W5-2 | 0 | 55943.832 | 52154.33 | 24048.492 | 0 |
| WASH3P | C4AMC7 | 0 | 0 | 0 | 0 | 0 |
| WASHC1 | A8K0Z3 | 0 | 0 | 0 | 0 | 0 |
| WASHC2A | Q641Q2-2 | 0 | 103778.89 | 0 | 87616.74 | 0 |
| WASHC2C | Q9Y4E1-1 | 0 | 109273.56 | 0 | 90689.03 | 0 |
| WASHC4 | Q2M389-2 | 0 | 0 | 0 | 0 | 0 |
| WASHC5 | Q12768 | 0 | 0 | 0 | 0 | 0 |

| Gene | ID | s1_11 | s1_12 | s1_13 | s1_14 | s1_15 |
| --- | --- | --- | --- | --- | --- | --- |
| WASL | O00401 | 0 | 166926.25 | 0 | 174904.69 | 0 |
| WBP11 | Q9Y2W2 | 28489.086 | 0 | 0 | 0 | 0 |
| WBP2 | Q969T9-2 | 0 | 0 | 0 | 0 | 0 |
| WBP4 | O75554-2 | 0 | 0 | 0 | 0 | 0 |
| WDFY1 | Q8IWB7 | 0 | 0 | 0 | 403780.7 | 0 |
| WDHD1 | O75717-2 | 0 | 55241.51 | 0 | 72474.03 | 0 |
| WDHD1 | O75717 | 0 | 0 | 0 | 0 | 0 |
| WDR1 | O75083 | 1085083.674 | 324729.583 | 818516.624 | 470140.906 | 0 |
| WDR11 | Q9BZH6 | 0 | 0 | 0 | 0 | 0 |
| WDR12 | Q9GZL7 | 0 | 0 | 0 | 0 | 0 |
| WDR13 | Q9H1Z4-2 | 0 | 0 | 0 | 0 | 0 |
| WDR18 | Q9BV38 | 0 | 198540.16 | 161709.84 | 186660.77 | 0 |
| WDR26 | Q9H7D7-2 | 0 | 32571.928 | 0 | 0 | 0 |
| WDR27 | A2RRH5-4 | 0 | 0 | 0 | 0 | 0 |
| WDR3 | Q9UNX4 | 0 | 145682.11 | 0 | 0 | 0 |
| WDR33 | Q9C0J8 | 0 | 863735.634 | 50911.73 | 660425.56 | 0 |
| WDR36 | Q8NI36 | 0 | 0 | 0 | 0 | 0 |
| WDR37 | Q9Y2I8-2 | 0 | 0 | 0 | 97655.336 | 0 |
| WDR4 | P57081-2 | 0 | 0 | 0 | 0 | 0 |
| WDR43 | Q15061 | 0 | 69468.66 | 0 | 0 | 0 |
| WDR44 | Q5JSH3-2 | 0 | 0 | 0 | 0 | 0 |
| WDR45B | Q5MNZ6 | 0 | 0 | 0 | 0 | 0 |
| WDR46 | O15213 | 0 | 0 | 0 | 0 | 0 |
| WDR48 | Q8TAF3-4 | 0 | 0 | 0 | 0 | 0 |
| WDR5 | P61964 | 498358.34 | 199662.834 | 56785.793 | 156836.19 | 0 |
| WDR6 | Q9NNW5 | 0 | 0 | 0 | 0 | 0 |
| WDR61 | Q9GZS3 | 504468.246 | 639748.1 | 432972.8 | 538675.176 | 0 |
| WDR62 | O43379-4 | 0 | 0 | 0 | 0 | 0 |
| WDR70 | Q9NW82 | 49189.293 | 85529.83 | 31692.76 | 129816.03 | 0 |
| WDR76 | Q9H967 | 0 | 0 | 0 | 0 | 0 |
| WDR77 | Q9BQA1 | 0 | 131106.144 | 0 | 59283.844 | 0 |
| WDR82 | Q6UXN9 | 1423238.91 | 885370.58 | 1151105.578 | 988362.99 | 0 |
| WDR83OS | Q9Y284 | 0 | 0 | 0 | 0 | 0 |
| WDR89 | Q96FK6 | 0 | 0 | 0 | 0 | 0 |
| WDR92 | Q96MX6-2 | 0 | 86148.95 | 0 | 0 | 0 |
| WFS1 | O76024 | 0 | 0 | 0 | 0 | 0 |
| WHAMM | Q8TF30 | 0 | 0 | 0 | 0 | 0 |
| WIPF1 | O43516-2 | 0 | 0 | 0 | 0 | 0 |
| WIPI1 | Q5MNZ9-2 | 0 | 0 | 0 | 0 | 0 |
| WIPI2 | Q9Y4P8-4 | 0 | 49567.438 | 0 | 58911.25 | 0 |
| WIPI2 | Q9Y4P8-2 | 0 | 0 | 0 | 0 | 0 |
| WIZ | O95785-3 | 0 | 0 | 0 | 0 | 0 |
| WLS | Q5T9L3-2 | 0 | 0 | 26551.61 | 0 | 0 |

| Gene | ID | s1_11 | s1_12 | s1_13 | s1_14 | s1_15 |
| --- | --- | --- | --- | --- | --- | --- |
| WNK1 | Q9H4A3-5 | 0 | 0 | 0 | 48413.71 | 0 |
| WNK1 | Q9H4A3-2 | 0 | 0 | 0 | 0 | 0 |
| WRNIP1 | Q96S55-2 | 0 | 0 | 0 | 0 | 0 |
| WSCD1 | Q658N2 | 0 | 0 | 0 | 0 | 0 |
| WT1 | P19544-2 | 0 | 0 | 0 | 0 | 0 |
| WTAP | Q15007 | 0 | 150662.65 | 59403.93 | 105602.9 | 0 |
| XAB2 | Q9HCS7 | 0 | 146752.79 | 56385.566 | 85908.88 | 0 |
| XIRP1 | Q702N8-2 | 0 | 0 | 0 | 0 | 0 |
| XIRP1 | Q702N8 | 0 | 0 | 0 | 0 | 0 |
| XIRP2 | A4UGR9-2 | 0 | 0 | 0 | 0 | 0 |
| XP32 | Q5T750 | 0 | 0 | 0 | 0 | 0 |
| XPA | P23025 | 227810.98 | 92246.26 | 0 | 0 | 0 |
| XPNPEP1 | Q9NQW7-3 | 284001.8 | 361278.34 | 566644.94 | 327902.8 | 0 |
| XPNPEP1 | Q9NQW7-2 | 0 | 0 | 0 | 0 | 0 |
| XPNPEP3 | Q9NQH7-2 | 0 | 0 | 0 | 0 | 0 |
| XPO1 | O14980 | 489353.28 | 446451.16 | 958734.34 | 659828.76 | 0 |
| XPO4 | Q9C0E2 | 0 | 0 | 0 | 0 | 0 |
| XPO5 | Q9HAV4 | 232920.53 | 127625.1 | 190315.86 | 111791.96 | 0 |
| XPO7 | Q9UIA9 | 0 | 128879.35 | 209570.594 | 162966.45 | 0 |
| XPOT | O43592 | 0 | 115728.32 | 0 | 127624.05 | 0 |
| XRCC1 | P18887 | 194537.1 | 145435.55 | 0 | 149946.31 | 0 |
| XRCC4 | Q13426-2 | 305244.9 | 0 | 0 | 0 | 0 |
| XRCC5 | P13010 | 1283724.94 | 2492281.18 | 1814073.82 | 2290515.266 | 0 |
| XRCC6 | P12956 | 1607202.49 | 2182668.057 | 2130957.985 | 2258466.394 | 0 |
| XRN2 | Q9H0D6-2 | 0 | 157384.56 | 279754.24 | 177613.052 | 0 |
| XRN2 | Q9H0D6 | 44143.48 | 42636.695 | 42138.555 | 36978.613 | 0 |
| XXYLT1 | Q8NBI6 | 0 | 0 | 0 | 0 | 0 |
| XYLB | O75191-2 | 0 | 0 | 0 | 0 | 0 |
| XYLT1 | Q86Y38 | 0 | 0 | 0 | 0 | 0 |
| YAP1 | P46937-2 | 493084.374 | 213034.578 | 231921.015 | 155144.198 | 0 |
| YARS1 | P54577 | 0 | 143223.86 | 385866.3 | 134715.89 | 0 |
| YARS2 | Q9Y2Z4 | 87464.1 | 0 | 0 | 0 | 0 |
| YBX1 | P67809 | 3584573.8 | 2495087 | 3291656.76 | 1305737.23 | 0 |
| YBX3 | P16989 | 0 | 2167153 | 0 | 2520568.8 | 0 |
| YBX3 | P16989-2 | 0 | 2167153 | 0 | 2520568.8 | 0 |
| YES1 | P07947 | 0 | 74919.28 | 0 | 81069.3 | 0 |
| YIF1A | O95070 | 0 | 0 | 48436.8 | 0 | 0 |
| YIF1B | Q5BJH7-2 | 0 | 0 | 0 | 0 | 0 |
| YIF1B | Q5BJH7-3 | 0 | 0 | 46863.086 | 0 | 0 |
| YIPF3 | Q9GZM5 | 0 | 0 | 0 | 0 | 0 |
| YIPF5 | Q969M3-3 | 0 | 0 | 0 | 0 | 0 |
| YJU2 | Q9BW85 | 0 | 0 | 0 | 0 | 0 |
| YKT6 | O15498 | 221390.02 | 74860.83 | 184639.23 | 96420.03 | 0 |

| Gene | ID | s1_11 | s1_12 | s1_13 | s1_14 | s1_15 |
| --- | --- | --- | --- | --- | --- | --- |
| YLPM1 | P49750-1 | 72643.49 | 121628.032 | 95540.178 | 81412.09 | 0 |
| YME1L1 | Q96TA2-2 | 0 | 27896.346 | 40710.168 | 0 | 0 |
| YOD1 | Q5VVQ6-2 | 0 | 0 | 0 | 0 | 0 |
| YTHDC1 | Q96MU7-2 | 0 | 0 | 0 | 0 | 0 |
| YTHDF2 | Q9Y5A9 | 0 | 0 | 0 | 0 | 0 |
| YTHDF3 | Q7Z739 | 0 | 0 | 0 | 0 | 0 |
| YWHAB | P31946 | 2588673.8 | 794293.5 | 2663594 | 912724.1 | 0 |
| YWHAB | P31946-2 | 76623.695 | 141941.068 | 211600.764 | 235815.77 | 0 |
| YWHAE | P62258 | 4655746.738 | 3654478.914 | 5894265.3 | 3863878.09 | 0 |
| YWHAG | P61981 | 2562692.133 | 1518592.962 | 1964900.866 | 1560301.83 | 0 |
| YWHAH | Q04917 | 1307170.11 | 1026596.748 | 1637084.685 | 1082638.96 | 0 |
| YWHAQ | P27348 | 3325617.62 | 1578918.622 | 4339986.56 | 1846583.27 | 0 |
| YWHAZ | P63104 | 4059545.234 | 2497826.28 | 5299452.2 | 3327031.28 | 0 |
| YY1 | P25490 | 0 | 188356.06 | 0 | 158946.06 | 0 |
| ZADH2 | Q8N4Q0 | 0 | 0 | 0 | 0 | 0 |
| ZBED6 | P86452 | 0 | 0 | 0 | 0 | 0 |
| ZBTB34 | Q8NCN2 | 0 | 30341.793 | 0 | 0 | 0 |
| ZBTB47 | Q9UFB7-2 | 0 | 0 | 0 | 0 | 0 |
| ZBTB8OS | Q8IWT0-2 | 0 | 0 | 0 | 0 | 0 |
| ZC3H11A | O75152 | 0 | 0 | 0 | 0 | 0 |
| ZC3H13 | Q5T200 | 0 | 0 | 0 | 0 | 0 |
| ZC3H14 | Q6PJT7-2 | 0 | 0 | 0 | 0 | 0 |
| ZC3H14 | Q6PJT7-10 | 0 | 0 | 0 | 0 | 0 |
| ZC3H15 | Q8WU90 | 0 | 0 | 0 | 0 | 0 |
| ZC3H18 | Q86VM9 | 294752.94 | 131398.406 | 0 | 140920.66 | 0 |
| ZC3H4 | Q9UPT8 | 60120.105 | 56124.34 | 48602.875 | 127121.807 | 0 |
| ZC3H7A | Q8IWR0 | 0 | 0 | 0 | 0 | 0 |
| ZC3H7B | Q9UGR2 | 0 | 0 | 0 | 0 | 0 |
| ZC3HAV1 | Q7Z2W4-2 | 0 | 0 | 0 | 0 | 0 |
| ZC3HAV1L | Q96H79 | 0 | 451277.97 | 70948.32 | 454867.9 | 0 |
| ZC3HAV1L | Q96H79-2 | 0 | 0 | 0 | 0 | 0 |
| ZC3HC1 | Q86WB0 | 0 | 94200.92 | 0 | 0 | 0 |
| ZCCHC3 | Q9NUD5 | 117111.83 | 308741.83 | 417353.24 | 360710.03 | 0 |
| ZCCHC8 | Q6NZY4 | 0 | 81732.266 | 0 | 83565.516 | 0 |
| ZCCHC8 | Q6NZY4-2 | 44048.285 | 51824.26 | 64625.164 | 43959.88 | 0 |
| ZCRB1 | Q8TBF4 | 0 | 0 | 0 | 0 | 0 |
| ZDHHC13 | Q8IUH4 | 0 | 0 | 0 | 0 | 0 |
| ZDHHC17 | Q8IUH5-2 | 0 | 0 | 0 | 0 | 0 |
| ZDHHC20 | Q5W0Z9-3 | 0 | 0 | 0 | 0 | 0 |
| ZDHHC3 | Q9NYG2-2 | 0 | 0 | 0 | 0 | 0 |
| ZEB1 | P37275-2 | 0 | 0 | 0 | 0 | 0 |
| ZEB2 | O60315-2 | 0 | 0 | 0 | 0 | 0 |
| ZFAND1 | Q8TCF1-3 | 0 | 0 | 0 | 0 | 0 |

| Gene | ID | s1_11 | s1_12 | s1_13 | s1_14 | s1_15 |
| --- | --- | --- | --- | --- | --- | --- |
| ZFHX2 | Q9C0A1 | 0 | 0 | 0 | 0 | 0 |
| ZFHX3 | Q15911-2 | 0 | 0 | 0 | 0 | 0 |
| ZFHX3 | Q15911 | 0 | 0 | 0 | 0 | 0 |
| ZFHX4 | Q86UP3-2 | 43901.855 | 162654.18 | 0 | 99815.4 | 0 |
| ZFP36L1 | Q07352 | 0 | 0 | 0 | 0 | 0 |
| ZFP36L2 | P47974 | 0 | 0 | 0 | 0 | 0 |
| ZFP64 | Q9NTW7-3 | 0 | 0 | 0 | 0 | 0 |
| ZFPL1 | O95159 | 0 | 0 | 13043.761 | 0 | 0 |
| ZFR | Q96KR1 | 56220.547 | 114882.742 | 51918.043 | 135863.013 | 0 |
| ZFY | P08048-2 | 0 | 0 | 0 | 0 | 0 |
| ZFYVE16 | Q7Z3T8 | 0 | 0 | 0 | 0 | 0 |
| ZFYVE19 | Q96K21 | 0 | 0 | 0 | 0 | 0 |
| ZFYVE21 | Q9BQ24-2 | 0 | 0 | 0 | 0 | 0 |
| ZGPAT | Q8N5A5-2 | 0 | 0 | 0 | 0 | 0 |
| ZHX1 | Q9UKY1 | 0 | 0 | 0 | 0 | 0 |
| ZKSCAN1 | P17029 | 0 | 0 | 0 | 0 | 0 |
| ZMAT2 | Q96NC0 | 0 | 0 | 0 | 0 | 0 |
| ZMIZ1 | Q9ULJ6 | 0 | 0 | 0 | 0 | 0 |
| ZMIZ2 | Q8NF64-2 | 0 | 0 | 0 | 0 | 0 |
| ZMPSTE24 | O75844 | 0 | 0 | 14653.343 | 7511.258 | 0 |
| ZMYM2 | Q9UBW7 | 0 | 46676.113 | 0 | 0 | 0 |
| ZMYM3 | Q14202-2 | 0 | 81549.15 | 0 | 89801.41 | 0 |
| ZMYM4 | Q5VZL5-2 | 0 | 70426.89 | 0 | 63689.79 | 0 |
| ZMYM4 | Q5VZL5-4 | 0 | 64006.06 | 0 | 0 | 0 |
| ZMYND8 | Q9ULU4-11 | 0 | 74169.21 | 33375.07 | 0 | 0 |
| ZNF143 | P52747-2 | 0 | 0 | 0 | 0 | 0 |
| ZNF148 | Q9UQR1 | 0 | 126107.196 | 43627.04 | 93695.16 | 0 |
| ZNF185 | O15231-3 | 0 | 25869.38 | 0 | 40750.727 | 0 |
| ZNF185 | O15231-4 | 0 | 30585.598 | 0 | 48179.945 | 0 |
| ZNF185 | O15231 | 0 | 31084.08 | 0 | 47249.805 | 0 |
| ZNF185 | O15231-2 | 0 | 0 | 0 | 0 | 0 |
| ZNF207 | O43670-2 | 0 | 66385.664 | 98104.322 | 63268.91 | 0 |
| ZNF22 | P17026 | 0 | 0 | 0 | 0 | 0 |
| ZNF24 | P17028 | 0 | 0 | 0 | 0 | 0 |
| ZNF280C | Q8ND82 | 0 | 0 | 0 | 0 | 0 |
| ZNF326 | Q5BKZ1 | 162629.5 | 96270.934 | 0 | 102844.11 | 0 |
| ZNF346 | Q9UL40-2 | 0 | 73787.734 | 0 | 88655.74 | 0 |
| ZNF362 | Q5T0B9 | 0 | 77381.8 | 86658.87 | 56879.246 | 0 |
| ZNF384 | Q8TF68-2 | 51172.453 | 40119.46 | 44983.695 | 0 | 0 |
| ZNF423 | Q2M1K9-2 | 17926.982 | 38421.457 | 0 | 0 | 0 |
| ZNF428 | Q96B54 | 0 | 0 | 0 | 0 | 0 |
| ZNF462 | Q96JM2-3 | 0 | 32774.285 | 47292.887 | 0 | 0 |
| ZNF503 | Q96F45-2 | 0 | 0 | 0 | 0 | 0 |

| Gene | ID | s1_11 | s1_12 | s1_13 | s1_14 | s1_15 |
|---|---|---|---|---|---|---|
| ZNF512 | Q96ME7-3 | 95085.35 | 96257.244 | 454362.356 | 275603.557 | 0 |
| ZNF512B | Q96KM6 | 0 | 0 | 0 | 0 | 0 |
| ZNF516 | Q92618 | 0 | 0 | 0 | 0 | 0 |
| ZNF521 | Q96K83 | 0 | 73822.04 | 46221.79 | 0 | 0 |
| ZNF532 | Q9HCE3 | 58581.5 | 131622.533 | 0 | 98625.69 | 0 |
| ZNF574 | Q6ZN55 | 0 | 0 | 0 | 0 | 0 |
| ZNF579 | Q8NAF0 | 0 | 0 | 0 | 0 | 0 |
| ZNF609 | O15014 | 0 | 0 | 0 | 0 | 0 |
| ZNF618 | Q5T7W0-2 | 0 | 97549.625 | 0 | 62819.344 | 0 |
| ZNF629 | Q9UEG4 | 0 | 0 | 0 | 0 | 0 |
| ZNF638 | Q14966-3 | 0 | 0 | 0 | 101106.95 | 0 |
| ZNF638 | Q14966 | 79022.375 | 92316.66 | 106151.16 | 50927.82 | 0 |
| ZNF644 | Q9H582 | 0 | 0 | 0 | 0 | 0 |
| ZNF703 | Q9H7S9 | 0 | 0 | 0 | 0 | 0 |
| ZNF740 | Q8NDX6 | 0 | 0 | 0 | 0 | 0 |
| ZNF768 | Q9H5H4 | 0 | 0 | 0 | 0 | 0 |
| ZNF770 | Q6IQ21 | 0 | 0 | 0 | 0 | 0 |
| ZNF787 | Q6DD87 | 0 | 0 | 0 | 0 | 0 |
| ZNF830 | Q96NB3 | 0 | 0 | 0 | 0 | 0 |
| ZPR1 | O75312 | 166485.11 | 37412.883 | 0 | 41548.07 | 0 |
| ZRANB2 | O95218-2 | 0 | 0 | 0 | 0 | 0 |
| ZSCAN18 | Q8TBC5-2 | 0 | 0 | 0 | 0 | 0 |
| ZSCAN23 | Q3MJ62 | 0 | 0 | 0 | 0 | 0 |
| ZW10 | O43264-2 | 0 | 0 | 324083.291 | 0 | 0 |
| ZYX | Q15942 | 0 | 35673.71 | 0 | 33045.727 | 0 |
| ZZEF1 | O43149 | 0 | 0 | 0 | 0 | 0 |
| ZZEF1 | O43149-3 | 0 | 0 | 0 | 0 | 0 |

| Gene | ID | s1_16 | s2_21 | s2_22 | s2_23 | s3_31 |
|---|---|---|---|---|---|---|
| A1BG | P04217 | 0 | 0 | 149857.1 | 477651.12 | 303837.72 |
| A1BG | P04217-2 | 0 | 0 | 0 | 0 | 0 |
| A2M | P01023 | 0 | 330990.28 | 810253.684 | 2197573.67 | 1256276.338 |
| A2ML1 | A8K2U0 | 0 | 0 | 0 | 0 | 0 |
| AAAS | Q9NRG9-2 | 0 | 0 | 0 | 0 | 53430.055 |
| AAAS | Q9NRG9 | 0 | 0 | 19010.264 | 0 | 0 |
| AADACL4 | Q5VUY2 | 0 | 0 | 0 | 0 | 0 |
| AAGAB | Q6PD74 | 0 | 0 | 0 | 0 | 0 |
| AAK1 | Q2M2I8-2 | 0 | 0 | 0 | 0 | 0 |
| AAMDC | Q9H7C9 | 0 | 0 | 0 | 0 | 0 |
| AAMDC | Q9H7C9-2 | 0 | 0 | 0 | 0 | 0 |
| AAMP | Q13685 | 0 | 0 | 0 | 0 | 0 |
| AAR2 | Q9Y312 | 0 | 0 | 103750.42 | 0 | 0 |
| AARS1 | P49588 | 244615.56 | 220648.34 | 252743.42 | 339322.34 | 216372.03 |
| AARS1 | P49588-2 | 0 | 0 | 0 | 31771.02 | 0 |
| AARS2 | Q5JTZ9 | 0 | 0 | 0 | 0 | 0 |
| AARSD1 | Q9BTE6-3 | 270180.94 | 0 | 404645.25 | 244790.23 | 0 |
| AASDHPPT | Q9NRN7 | 359404.72 | 0 | 166917.84 | 212882.36 | 182374.58 |
| AASS | Q9UDR5 | 0 | 0 | 118781.65 | 0 | 126263.29 |
| AATF | Q9NY61 | 0 | 0 | 0 | 0 | 0 |
| ABAT | P80404 | 0 | 0 | 151039.58 | 215571.72 | 127252.18 |
| ABCA8 | O94911-3 | 0 | 0 | 0 | 0 | 0 |
| ABCB6 | Q9NP58-4 | 0 | 40329.2 | 83938.8 | 137550.394 | 172142.585 |
| ABCB7 | O75027-2 | 0 | 31187.406 | 0 | 30895.729 | 0 |
| ABCB8 | Q9NUT2-2 | 0 | 0 | 0 | 0 | 0 |
| ABCC1 | P33527-2 | 0 | 0 | 0 | 0 | 0 |
| ABCC9 | O60706-2 | 0 | 0 | 0 | 24620.7 | 0 |
| ABCD1 | P33897 | 0 | 0 | 25492.402 | 0 | 0 |
| ABCD3 | P28288 | 0 | 0 | 0 | 0 | 0 |
| ABCE1 | P61221 | 431846.272 | 56055.277 | 427677.88 | 669403.243 | 624981.87 |
| ABCF1 | Q8NE71-2 | 137357.22 | 271625.75 | 215572 | 116144.72 | 0 |
| ABCF2 | Q9UG63-2 | 0 | 0 | 0 | 0 | 0 |
| ABCF3 | Q9NUQ8 | 0 | 0 | 110110.54 | 174841.89 | 117796.25 |
| ABCF3 | Q9NUQ8-2 | 0 | 0 | 0 | 0 | 0 |
| ABHD10 | Q9NUJ1 | 395241.16 | 255740.6 | 383228.66 | 334894.94 | 193880.72 |
| ABHD10 | Q9NUJ1-3 | 0 | 0 | 0 | 0 | 0 |
| ABHD11 | Q8NFV4-4 | 0 | 0 | 0 | 0 | 75294.03 |
| ABHD12 | Q8N2K0-2 | 0 | 0 | 0 | 0 | 0 |
| ABHD14B | Q96IU4 | 0 | 265343 | 168393.72 | 0 | 127337.67 |
| ABHD16A | O95870-2 | 0 | 0 | 0 | 0 | 0 |
| ABI1 | Q8IZP0-10 | 0 | 0 | 116813.98 | 0 | 0 |
| ABI1 | Q8IZP0-11 | 0 | 0 | 0 | 0 | 0 |
| ABI2 | Q9NYB9-2 | 0 | 0 | 0 | 0 | 0 |

| Gene | ID | s1_16 | s2_21 | s2_22 | s2_23 | s3_31 |
|---|---|---|---|---|---|---|
| ABI3BP | Q7Z7G0 | 0 | 97120.234 | 168384.1 | 517413.415 | 308516.4 |
| ABLIM1 | O14639-2 | 0 | 0 | 0 | 0 | 51441.457 |
| ABLIM2 | Q6H8Q1-9 | 0 | 0 | 0 | 0 | 0 |
| ABLIM2 | Q6H8Q1-2 | 0 | 0 | 0 | 0 | 0 |
| ABLIM3 | O94929-2 | 0 | 0 | 0 | 0 | 0 |
| ABLIM3 | O94929 | 0 | 0 | 0 | 52009.035 | 55927.82 |
| ABR | Q12979-2 | 0 | 0 | 0 | 0 | 0 |
| ABRA | Q8N0Z2 | 0 | 0 | 0 | 0 | 0 |
| ABRACL | Q9P1F3 | 0 | 0 | 76966.945 | 0 | 0 |
| ABRAXAS2 | Q15018 | 0 | 0 | 0 | 0 | 0 |
| ACAA1 | P09110 | 165635.33 | 0 | 117776.44 | 148849.52 | 0 |
| ACAA1 | P09110-2 | 0 | 0 | 0 | 0 | 0 |
| ACAA2 | P42765 | 563381.236 | 692210.5 | 524837.9 | 593009.24 | 497015.94 |
| ACACA | Q13085-2 | 0 | 0 | 0 | 0 | 0 |
| ACACA | Q13085 | 0 | 0 | 0 | 0 | 0 |
| ACACB | O00763-2 | 0 | 0 | 0 | 0 | 0 |
| ACAD8 | Q9UKU7 | 144510.23 | 0 | 102915.36 | 135475.83 | 0 |
| ACAD8 | Q9UKU7-3 | 0 | 0 | 0 | 0 | 0 |
| ACAD9 | Q9H845 | 0 | 0 | 149737.45 | 182763.11 | 0 |
| ACADM | P11310-2 | 580882.508 | 1184301.9 | 219090.22 | 423516.5 | 429893.4 |
| ACADS | P16219 | 0 | 0 | 105079.34 | 0 | 149222.53 |
| ACADSB | P45954-2 | 135954.05 | 0 | 120719.234 | 120050.12 | 89161.96 |
| ACADVL | P49748-3 | 184160.92 | 396448.22 | 365887.5 | 246005.52 | 174866.66 |
| ACAN | P16112-2 | 2216608.94 | 1805681.1 | 1808350.74 | 2827828.5 | 181440.066 |
| ACAN | P16112 | 162582.585 | 1448090.82 | 1279038.69 | 1471530.24 | 67623.05 |
| ACAP2 | Q15057 | 106166.03 | 0 | 222898.31 | 0 | 0 |
| ACAT1 | P24752 | 509539.156 | 789051.3 | 742248.94 | 599782.3 | 376355.94 |
| ACAT1 | P24752-2 | 0 | 0 | 0 | 0 | 0 |
| ACAT2 | Q9BWD1 | 917840.046 | 134463.94 | 567150.56 | 498493.84 | 506566.84 |
| ACBD3 | Q9H3P7 | 0 | 586072.7 | 146412.69 | 104734.45 | 89332.49 |
| ACHE | P22303 | 0 | 0 | 0 | 0 | 0 |
| ACIN1 | Q9UKV3 | 294215.15 | 244246.23 | 177611.38 | 160530.05 | 51680.434 |
| ACLY | P53396-2 | 540508.94 | 484501.653 | 739940.124 | 669032.018 | 387437.34 |
| ACO1 | P21399 | 478152.486 | 99964 | 452223.88 | 566956.44 | 459832.72 |
| ACO2 | Q99798 | 658748.03 | 769661.5 | 630699.2 | 601422 | 515841.28 |
| ACOT1 | Q86TX2 | 0 | 0 | 141406.33 | 143799.08 | 123123.3 |
| ACOT13 | Q9NPJ3-2 | 190388.48 | 0 | 168498.05 | 99639.5 | 82372.05 |
| ACOT2 | P49753 | 0 | 0 | 162452.81 | 143799.08 | 109925.41 |
| ACOT7 | O00154-4 | 370939.44 | 323157.03 | 304535.25 | 247231.94 | 155182.45 |
| ACOT9 | Q9Y305-2 | 0 | 0 | 231976.27 | 240728.67 | 330661.9 |
| ACOX1 | Q15067 | 0 | 0 | 0 | 0 | 0 |
| ACOX3 | O15254-2 | 0 | 0 | 0 | 0 | 0 |
| ACP1 | P24666 | 395666.274 | 385588.8 | 352220.62 | 204603.56 | 82747.95 |

| Gene | ID | s1_16 | s2_21 | s2_22 | s2_23 | s3_31 |
| --- | --- | --- | --- | --- | --- | --- |
| ACP1 | P24666-2 | 423558.7 | 349377.53 | 328151.53 | 224873.22 | 83156.17 |
| ACP2 | P11117 | 0 | 0 | 0 | 0 | 0 |
| ACP3 | P15309-2 | 0 | 0 | 0 | 0 | 0 |
| ACSF2 | Q96CM8-2 | 230464.81 | 332222.9 | 155542.61 | 102696.73 | 82781.31 |
| ACSF3 | Q4G176 | 0 | 0 | 45871.832 | 0 | 0 |
| ACSL1 | P33121 | 0 | 0 | 0 | 0 | 62619.375 |
| ACSL3 | O95573 | 0 | 0 | 135824.5 | 129352.652 | 71053.41 |
| ACSS1 | Q9NUB1-2 | 0 | 0 | 62775.035 | 0 | 0 |
| ACSS2 | Q9NR19-2 | 0 | 0 | 0 | 0 | 0 |
| ACSS3 | Q9H6R3 | 0 | 0 | 0 | 0 | 0 |
| ACTA1 | P68133 | 5433105.7 | 57004875.22 | 44114127.25 | 54025520.8 | 24728665.14 |
| ACTA2 | P62736 | 8401209.5 | 103419247.8 | 64631069 | 72216153.8 | 36712455.2 |
| ACTB | P60709 | 351502528 | 138862797.9 | 254786315.2 | 285253477.3 | 118469455.8 |
| ACTBL2 | Q562R1 | 50552604.4 | 102658457.5 | 39915287.8 | 39619506 | 4060240.4 |
| ACTC1 | P68032 | 9392459.2 | 117568251.6 | 67820859.66 | 72393137.9 | 37483692 |
| ACTG1 | P63261 | 344922986.5 | 135847824.9 | 243618339.8 | 281934430.8 | 120291291.8 |
| ACTG2 | P63267 | 7339984.7 | 83376361.53 | 52713780.66 | 68128176.1 | 36088252.5 |
| ACTG2 | P63267-2 | 838933.4 | 2027294.8 | 5207237.5 | 3037712 | 3998121.5 |
| ACTL6A | O96019 | 473235.072 | 376336.6 | 270624.06 | 262268.82 | 213796.592 |
| ACTN1 | P12814 | 4106827.22 | 2985250.08 | 5978971.58 | 4687569.14 | 3929547.1 |
| ACTN1 | P12814-2 | 3960787.74 | 2984683.11 | 5962453.5 | 4657569.5 | 3853727 |
| ACTN2 | P35609 | 3450271.7 | 3229597.1 | 4524413.81 | 4766283.84 | 4951293.54 |
| ACTN2 | P35609-2 | 3426249.19 | 3135163.95 | 4607276.57 | 4769012.5 | 4875649.27 |
| ACTN3 | Q08043 | 1555762.09 | 1626329.688 | 2395155.382 | 1902049.85 | 1486896.665 |
| ACTN4 | O43707 | 2945087.31 | 2580292.34 | 4326587.67 | 2911108.41 | 2972107.06 |
| ACTR10 | Q9NZ32 | 305737.4 | 57163.508 | 325415.34 | 321245 | 206554.78 |
| ACTR1A | P61163 | 1205330.471 | 391958.926 | 708596.98 | 831483.106 | 471449.2 |
| ACTR1B | P42025 | 701744.01 | 420496.7 | 390339.62 | 463436.53 | 307673.3 |
| ACTR2 | P61160-2 | 494761.84 | 369987.78 | 717093.06 | 596291.8 | 497154.66 |
| ACTR2 | P61160 | 0 | 0 | 0 | 0 | 0 |
| ACTR3 | P61158 | 895435.242 | 227595.55 | 1085715.6 | 1326211.414 | 783984.27 |
| ACTR6 | Q9GZN1-2 | 0 | 0 | 0 | 0 | 0 |
| ACY1 | Q03154 | 117766.15 | 0 | 88430.68 | 0 | 0 |
| ACY1 | Q03154-3 | 0 | 0 | 0 | 0 | 0 |
| ACYP1 | P07311 | 0 | 0 | 0 | 0 | 0 |
| ACYP2 | P14621 | 0 | 0 | 0 | 0 | 0 |
| ADAM10 | O14672 | 0 | 0 | 66248.8 | 0 | 0 |
| ADAM22 | Q9P0K1-2 | 0 | 0 | 0 | 0 | 0 |
| ADAM9 | Q13443-2 | 0 | 0 | 0 | 0 | 0 |
| ADAMTSL1 | Q8N6G6 | 0 | 30852.564 | 45707.16 | 31677.443 | 0 |
| ADAMTSL4 | Q6UY14-2 | 0 | 0 | 0 | 0 | 0 |
| ADAR | P55265-4 | 349132.298 | 161605.05 | 242223.62 | 246063.53 | 0 |
| ADAR | P55265-2 | 0 | 0 | 0 | 0 | 0 |

| Gene | ID | s1_16 | s2_21 | s2_22 | s2_23 | s3_31 |
|---|---|---|---|---|---|---|
| ADCY2 | Q08462-2 | 0 | 0 | 0 | 0 | 0 |
| ADCY6 | O43306-2 | 0 | 0 | 0 | 0 | 0 |
| ADD1 | P35611-3 | 0 | 539311.94 | 313122.6 | 228161.42 | 229563.75 |
| ADD1 | P35611-2 | 49415.453 | 0 | 39610.27 | 51223.86 | 61760.19 |
| ADD2 | P35612 | 0 | 0 | 141601.08 | 0 | 0 |
| ADD2 | P35612-2 | 0 | 0 | 0 | 0 | 0 |
| ADD3 | Q9UEY8-2 | 408451.11 | 544532.88 | 420115.03 | 497627.943 | 382418.71 |
| ADGRA2 | Q96PE1-2 | 0 | 0 | 0 | 0 | 0 |
| ADGRB2 | O60241-2 | 0 | 0 | 0 | 0 | 0 |
| ADGRE5 | P48960-2 | 0 | 0 | 0 | 40741.832 | 109474.92 |
| ADGRG2 | Q8IZP9-10 | 0 | 0 | 0 | 0 | 0 |
| ADGRL1 | O94910-2 | 0 | 0 | 0 | 0 | 0 |
| ADGRL2 | O95490-2 | 0 | 0 | 88600.24 | 46043.445 | 91277.984 |
| ADGRL3 | Q9HAR2-2 | 0 | 0 | 0 | 0 | 0 |
| ADH1 | P00330 | 6991706.08 | 9106854.67 | 4518204.696 | 2681148.443 | 538890.2 |
| ADH1B | P00325 | 0 | 0 | 0 | 0 | 0 |
| ADH5 | P11766 | 904019.8 | 540123.4 | 914028.1 | 570758.56 | 247360.7 |
| ADHFE1 | Q8IWW8 | 0 | 0 | 0 | 0 | 0 |
| ADI1 | Q9BV57 | 0 | 0 | 61843.688 | 0 | 0 |
| ADIPOQ | Q15848 | 0 | 0 | 0 | 0 | 0 |
| ADIRF | Q15847 | 0 | 0 | 0 | 0 | 0 |
| ADK | P55263-2 | 170127.4 | 286350.84 | 165219.38 | 225928.25 | 316775.4 |
| ADNP | Q9H2P0 | 172042.554 | 195926.39 | 153027.58 | 0 | 0 |
| ADPGK | Q9BRR6-2 | 0 | 0 | 227542.2 | 188987.28 | 173898.66 |
| ADPRHL1 | Q8NDY3 | 0 | 0 | 80643.71 | 263687.25 | 211158.17 |
| ADPRHL1 | Q8NDY3-2 | 0 | 0 | 0 | 0 | 0 |
| ADPRM | Q3LIE5-3 | 0 | 0 | 0 | 0 | 0 |
| ADPRS | Q9NX46 | 200805.25 | 213352.78 | 154685.88 | 140977.69 | 88063.95 |
| ADRM1 | Q16186 | 328165.96 | 78418.37 | 186132.06 | 282327.97 | 208043.48 |
| ADSL | P30566 | 168724.33 | 421513.66 | 183513.03 | 274134.12 | 240123.62 |
| ADSS1 | Q8N142 | 0 | 0 | 0 | 124733.055 | 120643.49 |
| ADSS1 | Q8N142-2 | 0 | 0 | 0 | 0 | 0 |
| ADSS2 | P30520 | 319470.28 | 0 | 206928.52 | 207820.58 | 132358.47 |
| AEBP1 | Q8IUX7 | 109238.47 | 279479.34 | 290964.72 | 365876.34 | 84833.234 |
| AEBP1 | Q8IUX7-2 | 0 | 0 | 0 | 0 | 0 |
| AFAP1 | Q8N556-2 | 0 | 0 | 0 | 0 | 0 |
| AFAP1L1 | Q8TED9-2 | 0 | 0 | 0 | 0 | 0 |
| AFAP1L2 | Q8N4X5-2 | 0 | 0 | 0 | 0 | 0 |
| AFDN | P55196-1 | 0 | 0 | 75408.26 | 118951.47 | 0 |
| AFG3L2 | Q9Y4W6 | 0 | 53713.004 | 97886.27 | 48437.156 | 45836.34 |
| AFM | P43652 | 0 | 0 | 0 | 0 | 0 |
| AFP | P02771 | 435260.7 | 2510736 | 6045169.457 | 44531316.98 | 8071658.146 |
| AGA | P20933 | 0 | 0 | 0 | 0 | 0 |

| Gene | ID | s1_16 | s2_21 | s2_22 | s2_23 | s3_31 |
|---|---|---|---|---|---|---|
| AGAP1 | Q9UPQ3-2 | 0 | 0 | 0 | 0 | 0 |
| AGAP3 | Q96P47-2 | 0 | 0 | 26361.982 | 0 | 0 |
| AGFG1 | P52594-2 | 23611.445 | 0 | 28094.32 | 77201.984 | 83838.63 |
| AGK | Q53H12 | 39425.656 | 77794.43 | 75409.01 | 85276.78 | 87093.77 |
| AGL | P35573 | 0 | 23435.947 | 271607.787 | 365028.724 | 341593.835 |
| AGMAT | Q9BSE5 | 0 | 0 | 0 | 0 | 0 |
| AGO1 | Q9UL18 | 0 | 0 | 62702.387 | 0 | 0 |
| AGO2 | Q9UKV8-2 | 0 | 0 | 77959.3 | 114062.23 | 78568.875 |
| AGPAT1 | Q99943 | 0 | 41024.33 | 33741.516 | 37776.938 | 0 |
| AGPAT3 | Q9NRZ7-2 | 0 | 0 | 0 | 0 | 0 |
| AGPAT4 | Q9NRZ5 | 0 | 0 | 0 | 0 | 0 |
| AGPAT5 | Q9NUQ2 | 0 | 27443.63 | 36082.207 | 34824.387 | 36027.664 |
| AGPS | O00116 | 86651.52 | 0 | 99525.03 | 0 | 0 |
| AGR2 | O95994 | 0 | 0 | 132928.53 | 0 | 0 |
| AGRN | O00468-3 | 93400.83 | 0 | 57671.434 | 124951.57 | 0 |
| AGRN | O00468-6 | 28507.807 | 61073.05 | 52074.258 | 86783.24 | 82774.3 |
| AGRN | O00468-2 | 0 | 0 | 0 | 0 | 0 |
| AGT | P01019 | 0 | 0 | 139431.33 | 1925855.4 | 625387.8 |
| AGTRAP | Q6RW13-2 | 0 | 0 | 0 | 0 | 0 |
| AHCTF1 | Q8WYP5-2 | 0 | 38452.215 | 39059.164 | 38545.35 | 33287.56 |
| AHCY | P23526 | 897502.334 | 982358.94 | 2315585.5 | 577102.3 | 547132 |
| AHCYL1 | O43865 | 0 | 265379.8 | 97820.22 | 0 | 0 |
| AHCYL1 | O43865-2 | 0 | 0 | 0 | 0 | 0 |
| AHCYL2 | Q96HN2-2 | 0 | 254865.03 | 126923.03 | 0 | 0 |
| AHDC1 | Q5TGY3 | 28605.883 | 37799.86 | 0 | 0 | 0 |
| AHNAK | Q09666 | 467733.1 | 942437.38 | 1338513.124 | 1211985.02 | 996515.41 |
| AHNAK2 | Q8IVF2-3 | 0 | 0 | 199885.33 | 272407.06 | 268278.16 |
| AHR | P35869 | 0 | 0 | 0 | 0 | 0 |
| AHSA1 | O95433 | 1166265.9 | 219374.17 | 304475.12 | 720208.5 | 634478.5 |
| AHSA1 | O95433-2 | 16533.135 | 0 | 0 | 23968.83 | 0 |
| AHSG | P02765 | 0 | 1382793.2 | 3339421.4 | 11803106.25 | 936211.748 |
| AIDA | Q96BJ3 | 111922.5 | 0 | 193105.98 | 152205.05 | 78739.375 |
| AIF1 | P55008-2 | 0 | 0 | 0 | 0 | 0 |
| AIF1L | Q9BQI0-2 | 52263.453 | 0 | 0 | 0 | 0 |
| AIFM1 | O95831-3 | 248233.31 | 0 | 144427.48 | 160296.77 | 0 |
| AIFM1 | O95831 | 59896.48 | 72799.85 | 75703.58 | 59188.89 | 60460.645 |
| AIMP1 | Q12904-2 | 293667.47 | 128692.53 | 155292.92 | 148500.4 | 147325.47 |
| AIMP2 | Q13155 | 0 | 248139.31 | 195565.95 | 270762.2 | 115782.06 |
| AIP | O00170 | 0 | 0 | 172640.62 | 0 | 125955.98 |
| AK1 | P00568 | 659335.1 | 581748.8 | 926148.3 | 2413675.76 | 2574033.39 |
| AK2 | P54819-2 | 492668.962 | 628447.8 | 326328.12 | 288864.03 | 286872.03 |
| AK3 | Q9UIJ7 | 175410.77 | 0 | 120599.31 | 110054.32 | 252348.62 |
| AK3 | Q9UIJ7-2 | 0 | 0 | 0 | 0 | 0 |

| Gene | ID | s1_16 | s2_21 | s2_22 | s2_23 | s3_31 |
|---|---|---|---|---|---|---|
| AKAP1 | Q92667 | 0 | 0 | 0 | 0 | 21312.791 |
| AKAP10 | O43572 | 0 | 0 | 0 | 0 | 0 |
| AKAP12 | Q02952 | 559702.541 | 520702.337 | 977404.71 | 1221683.79 | 958168.63 |
| AKAP12 | Q02952-2 | 0 | 0 | 0 | 34165.21 | 23831.129 |
| AKAP13 | Q12802-2 | 0 | 0 | 0 | 0 | 0 |
| AKAP17A | Q02040-2 | 0 | 0 | 0 | 0 | 0 |
| AKAP2 | Q9Y2D5-6 | 285494.97 | 159603.61 | 232546.75 | 282011.97 | 157104.94 |
| AKAP2 | Q9Y2D5-4 | 115011.441 | 72177.84 | 0 | 112713.667 | 83447.734 |
| AKAP6 | Q13023 | 0 | 0 | 0 | 0 | 0 |
| AKAP8 | O43823 | 192605.33 | 0 | 0 | 0 | 0 |
| AKAP8L | Q9ULX6 | 0 | 0 | 0 | 38284.734 | 52233.168 |
| AKAP9 | Q99996-1 | 0 | 0 | 0 | 37859.797 | 45022.996 |
| AKAP9 | Q99996-3 | 0 | 33301.93 | 37107.08 | 36919.652 | 36836.117 |
| AKR1A1 | P14550 | 627794.49 | 567343.6 | 631443.1 | 427555.72 | 279133.44 |
| AKR1B1 | P15121 | 929165.04 | 693772.9 | 512044.56 | 634264.8 | 599383.94 |
| AKR1B15 | C9JRZ8-2 | 0 | 0 | 0 | 0 | 0 |
| AKR1C1 | Q04828 | 0 | 197860.62 | 111934.45 | 150206.8 | 47500.074 |
| AKR1C2 | P52895 | 0 | 180827.3 | 108339.11 | 166129.72 | 57083.44 |
| AKR1C3 | P42330 | 0 | 306032.28 | 94322.28 | 0 | 0 |
| AKR7A2 | O43488 | 370705.22 | 932704.94 | 502470.8 | 230249.14 | 0 |
| AKT1 | P31749 | 183367.38 | 0 | 227673.38 | 201885.05 | 84470.05 |
| AKT1 | P31749-2 | 0 | 0 | 0 | 0 | 0 |
| AKT1S1 | Q96B36-3 | 0 | 0 | 0 | 0 | 0 |
| AKT2 | P31751 | 0 | 0 | 107028.76 | 120082.88 | 103265.89 |
| AKT3 | Q9Y243-2 | 0 | 0 | 0 | 0 | 0 |
| ALAD | P13716 | 0 | 0 | 161907.8 | 0 | 0 |
| ALB | P02768 | 1950479.95 | 12819529.53 | 23766785.66 | 103055843.4 | 29902533.93 |
| ALB | P02769 | 531724.129 | 5990208.5 | 6099791 | 15381746.49 | 215610.39 |
| ALCAM | Q13740-2 | 329098 | 417006.44 | 273941.8 | 265763.62 | 252342.61 |
| ALDH16A1 | Q8IZ83-3 | 0 | 0 | 115014.05 | 0 | 0 |
| ALDH18A1 | P54886 | 329295.2 | 341997.6 | 378196.38 | 428895.34 | 185400.84 |
| ALDH18A1 | P54886-2 | 0 | 0 | 0 | 0 | 0 |
| ALDH1A1 | P00352 | 1219133 | 343760.03 | 328938.1 | 344865.9 | 333236.62 |
| ALDH1A2 | O94788 | 254782.14 | 0 | 167363.98 | 196925.5 | 147060.03 |
| ALDH1A2 | O94788-2 | 0 | 0 | 0 | 0 | 0 |
| ALDH1A3 | P47895 | 0 | 0 | 86009.445 | 152839.6 | 0 |
| ALDH1B1 | P30837 | 300930.03 | 335962.3 | 199493.5 | 249167.22 | 209974.7 |
| ALDH1L1 | O75891-3 | 0 | 0 | 0 | 0 | 0 |
| ALDH1L2 | Q3SY69 | 0 | 0 | 91797.99 | 101956.09 | 91432.45 |
| ALDH2 | P05091 | 646935.44 | 339513.94 | 535509.44 | 329907.3 | 188860.14 |
| ALDH2 | P05091-2 | 0 | 0 | 0 | 0 | 0 |
| ALDH3A2 | P51648-2 | 268654.84 | 0 | 276596.44 | 31095.531 | 0 |
| ALDH4A1 | P30038 | 0 | 0 | 65227.656 | 217191.5 | 133254.73 |

| Gene | ID | s1_16 | s2_21 | s2_22 | s2_23 | s3_31 |
| --- | --- | --- | --- | --- | --- | --- |
| ALDH4A1 | P30038-2 | 0 | 0 | 0 | 0 | 0 |
| ALDH5A1 | P51649 | 0 | 0 | 161563.4 | 0 | 0 |
| ALDH5A1 | P51649-2 | 0 | 0 | 0 | 0 | 0 |
| ALDH6A1 | Q02252-2 | 151965.44 | 234393.38 | 116464.65 | 168427.94 | 77327.1 |
| ALDH7A1 | P49419-2 | 436095.53 | 881663.1 | 542427.06 | 389644.12 | 337309.62 |
| ALDH9A1 | P49189 | 183938.84 | 418542.34 | 343483.2 | 340613.62 | 273322.9 |
| ALDH9A1 | P49189-2 | 31088.78 | 0 | 0 | 0 | 0 |
| ALDOA | P00883 | 4770783.14 | 6556317.62 | 7405077.41 | 7634620.67 | 4115410.72 |
| ALDOA | P04075 | 5594951.336 | 6618022 | 8227301.213 | 9369245.15 | 5248028.108 |
| ALDOA | P04075-2 | 5829307.6 | 6805951.25 | 8446714.23 | 9508022.7 | 5357740.516 |
| ALDOB | P05062 | 0 | 0 | 0 | 0 | 0 |
| ALDOC | P09972 | 1781771.75 | 955097 | 1701678.2 | 3077828.72 | 1436609.5 |
| ALG1 | Q9BT22 | 0 | 0 | 0 | 0 | 0 |
| ALG11 | Q2TAA5 | 0 | 0 | 28632.496 | 0 | 0 |
| ALG12 | Q9BV10 | 0 | 0 | 37840.605 | 0 | 0 |
| ALG2 | Q9H553 | 0 | 11900.24 | 68706.26 | 87445.545 | 0 |
| ALG3 | Q92685-2 | 0 | 0 | 0 | 0 | 0 |
| ALG6 | Q9Y672 | 0 | 0 | 0 | 0 | 0 |
| ALG9 | Q9H6U8-2 | 0 | 0 | 0 | 0 | 0 |
| ALG9 | Q9H6U8-3 | 0 | 0 | 0 | 0 | 0 |
| ALKBH4 | Q9NXW9 | 0 | 0 | 0 | 0 | 0 |
| ALKBH5 | Q6P6C2-1 | 0 | 0 | 59962.41 | 0 | 0 |
| ALOX12B | O75342 | 0 | 0 | 0 | 0 | 0 |
| ALPK3 | Q96L96 | 0 | 0 | 0 | 0 | 0 |
| ALPL | P05186 | 0 | 0 | 0 | 0 | 0 |
| ALPL | P05186-2 | 0 | 0 | 0 | 0 | 0 |
| ALS2 | Q96Q42 | 0 | 0 | 0 | 0 | 0 |
| ALX4 | Q9H161 | 0 | 0 | 0 | 0 | 0 |
| ALYREF | Q86V81 | 655943.275 | 313438.12 | 443612.5 | 359057.9 | 168849.14 |
| AMBP | P02760 | 375236.06 | 396604.23 | 330370.16 | 1206042.58 | 416031.03 |
| AMFR | Q9UKV5 | 0 | 0 | 0 | 0 | 0 |
| AMPD1 | P23109-2 | 0 | 0 | 0 | 0 | 0 |
| AMPD2 | Q01433 | 0 | 176056.42 | 141619.47 | 162318.75 | 0 |
| AMPH | P49418-2 | 0 | 0 | 76189.95 | 0 | 0 |
| ANAPC1 | Q9H1A4 | 0 | 0 | 0 | 0 | 0 |
| ANAPC16 | Q96DE5 | 0 | 0 | 0 | 0 | 0 |
| ANAPC2 | Q9UJX6-2 | 0 | 0 | 0 | 0 | 0 |
| ANAPC4 | Q9UJX5-2 | 0 | 0 | 0 | 0 | 0 |
| ANAPC5 | Q9UJX4-3 | 0 | 0 | 0 | 0 | 0 |
| ANAPC7 | Q9UJX3-2 | 0 | 0 | 0 | 0 | 0 |
| ANG | P03950 | 0 | 0 | 0 | 0 | 0 |
| ANGPTL2 | Q9UKU9 | 0 | 0 | 0 | 0 | 45693.438 |
| ANGPTL6 | Q8NI99 | 0 | 0 | 0 | 42275.89 | 0 |

| Gene | ID | s1_16 | s2_21 | s2_22 | s2_23 | s3_31 |
| --- | --- | --- | --- | --- | --- | --- |
| ANGPTL7 | O43827 | 0 | 0 | 0 | 0 | 0 |
| ANK1 | P16157-17 | 0 | 0 | 0 | 0 | 0 |
| ANK1 | P16157-3 | 0 | 0 | 107761.35 | 89596.664 | 151182.464 |
| ANK2 | Q01484 | 0 | 525328.9 | 275139.34 | 295124.038 | 253698.29 |
| ANK2 | Q01484-7 | 0 | 0 | 0 | 222144.565 | 223243.63 |
| ANK2 | Q01484-5 | 0 | 44419.297 | 0 | 74620.125 | 78970.64 |
| ANK3 | Q12955 | 0 | 0 | 0 | 0 | 181132.202 |
| ANKFY1 | Q9P2R3-4 | 185517.64 | 159014.25 | 133883.98 | 186354.73 | 116624.63 |
| ANKFY1 | Q9P2R3-2 | 0 | 0 | 0 | 0 | 0 |
| ANKHD1 | Q8IWZ3-4 | 17541.104 | 0 | 102015.34 | 157188.19 | 59296.125 |
| ANKHD1 | Q8IWZ3-3 | 0 | 0 | 0 | 0 | 0 |
| ANKMY2 | Q8IV38 | 0 | 0 | 107989.83 | 107913.09 | 0 |
| ANKRD13A | Q8IZ07 | 0 | 0 | 74175.78 | 0 | 0 |
| ANKRD17 | O75179-2 | 18101.068 | 0 | 76006.375 | 51705.6 | 59314.758 |
| ANKRD2 | Q9GZV1 | 0 | 0 | 0 | 159746.62 | 143677.98 |
| ANKRD2 | Q9GZV1-2 | 0 | 0 | 0 | 0 | 0 |
| ANKRD27 | Q96NW4 | 0 | 0 | 0 | 0 | 0 |
| ANKRD28 | O15084-1 | 0 | 0 | 0 | 0 | 0 |
| ANKRD6 | Q9Y2G4-1 | 0 | 0 | 0 | 0 | 0 |
| ANKS1A | Q92625 | 0 | 0 | 0 | 0 | 0 |
| ANLN | Q9NQW6-2 | 0 | 0 | 0 | 0 | 0 |
| ANO10 | Q9NW15-5 | 0 | 0 | 37689.793 | 28464.738 | 0 |
| ANO6 | Q4KMQ2-2 | 0 | 0 | 41971.105 | 0 | 0 |
| ANP32A | P39687 | 8447132.964 | 2120572 | 4861562.5 | 2750386 | 843258.8 |
| ANP32B | Q92688-2 | 10053533.56 | 2704413.8 | 5521422 | 3134225.2 | 959564 |
| ANP32E | Q9BTT0 | 2585339.605 | 132707.84 | 802804.3 | 997724 | 660409.56 |
| ANPEP | P15144 | 0 | 0 | 0 | 0 | 0 |
| ANTXR2 | P58335-4 | 0 | 0 | 0 | 0 | 0 |
| ANXA1 | P04083 | 281662.493 | 619016.748 | 1381708.364 | 1836315.096 | 1657432.64 |
| ANXA11 | P50995-2 | 201092.205 | 311248.04 | 368498.55 | 288830.845 | 253869.94 |
| ANXA2 | P07355 | 1833503.81 | 3031593.356 | 6633153.257 | 4807562.286 | 2613287.295 |
| ANXA3 | P12429 | 0 | 0 | 204985.78 | 163513.83 | 0 |
| ANXA4 | P09525 | 227630.7 | 270435.2 | 455252.34 | 260741.06 | 236981.89 |
| ANXA5 | P08758 | 1295359.478 | 755414.5 | 2180933.5 | 2172057.08 | 1912603.402 |
| ANXA6 | P08133 | 2906663.79 | 3530064.16 | 6825777.931 | 4981539.51 | 2789361.496 |
| ANXA7 | P20073-2 | 180834.496 | 257746.01 | 324662.56 | 270383.014 | 227760.05 |
| ANXA8 | P13928 | 0 | 0 | 0 | 0 | 0 |
| ANXA8 | P13928-3 | 0 | 0 | 0 | 0 | 0 |
| ANXA8L1 | Q5VT79 | 0 | 0 | 0 | 0 | 93947.734 |
| AOC3 | Q16853 | 0 | 0 | 0 | 0 | 0 |
| AOC3 | Q16853-2 | 0 | 0 | 0 | 0 | 0 |
| AP1B1 | Q10567-3 | 242216.98 | 203236.52 | 341343.03 | 453080.94 | 313813 |
| AP1B1 | Q10567-2 | 27627.262 | 176145.38 | 75284.39 | 136254.785 | 78834.336 |

| Gene | ID | s1_16 | s2_21 | s2_22 | s2_23 | s3_31 |
|---|---|---|---|---|---|---|
| AP1G1 | O43747-2 | 0 | 0 | 93711.12 | 178018.56 | 111630.92 |
| AP1M1 | Q9BXS5-2 | 0 | 0 | 178389.05 | 179523.66 | 102993.414 |
| AP1S1 | P61966 | 0 | 0 | 0 | 0 | 0 |
| AP1S2 | P56377 | 0 | 0 | 0 | 0 | 0 |
| AP2A1 | O95782-2 | 334689.657 | 203603.7 | 417725.22 | 544799.104 | 482761.544 |
| AP2A2 | O94973-2 | 640474.44 | 140270.4 | 574704.7 | 724718.94 | 588669.7 |
| AP2A2 | O94973 | 83941.65 | 103144.19 | 121824.86 | 130694.88 | 103819.914 |
| AP2B1 | P63010-2 | 311206.214 | 389397.266 | 449423.47 | 567601.614 | 459201.02 |
| AP2M1 | Q96CW1-2 | 34596.62 | 192959.91 | 388419.206 | 445422.353 | 432283.763 |
| AP2S1 | P53680 | 254181.86 | 124068.54 | 211161.654 | 259502.018 | 196355.527 |
| AP2S1 | P53680-2 | 0 | 17391.701 | 0 | 43344.797 | 52690.465 |
| AP3B1 | O00203 | 0 | 0 | 144511.05 | 244751.53 | 159798.33 |
| AP3B1 | O00203-3 | 0 | 0 | 0 | 0 | 0 |
| AP3D1 | O14617-5 | 0 | 119715.945 | 138169.64 | 228777.97 | 156563.89 |
| AP3D1 | O14617-2 | 0 | 0 | 0 | 0 | 0 |
| AP3D1 | O14617-4 | 0 | 21253.96 | 43871.92 | 0 | 0 |
| AP3M1 | Q9Y2T2 | 0 | 0 | 216023.78 | 165719.97 | 118960.94 |
| AP3M2 | P53677-2 | 0 | 0 | 0 | 0 | 0 |
| AP3S1 | Q92572 | 0 | 0 | 0 | 0 | 0 |
| APAF1 | O14727-4 | 0 | 0 | 0 | 0 | 0 |
| APCS | P02743 | 0 | 0 | 0 | 0 | 0 |
| APEH | P13798 | 250716.11 | 726445.44 | 203697.97 | 229199.81 | 182537.28 |
| APEX1 | P27695 | 1244289.274 | 347048.5 | 679465.2 | 532768.1 | 446339.44 |
| API5 | Q9BZZ5-2 | 400785.94 | 309636.44 | 177928.42 | 343226.1 | 227820.19 |
| APIP | Q96GX9-3 | 0 | 0 | 144353.75 | 0 | 0 |
| APMAP | Q9HDC9 | 250060.22 | 772754.6 | 285658.12 | 519516.85 | 460775.505 |
| APMAP | Q9HDC9-2 | 0 | 0 | 0 | 0 | 0 |
| APOA1 | P02647 | 0 | 1668161.9 | 3676187.8 | 8584361.375 | 2075176.453 |
| APOA2 | P02652 | 0 | 0 | 95560.12 | 625263.56 | 464136.75 |
| APOA4 | P06727 | 0 | 0 | 0 | 0 | 0 |
| APOB | P04114 | 180044.47 | 269632.54 | 508607.46 | 1775471.272 | 797474.11 |
| APOBEC2 | Q9Y235 | 0 | 699583.75 | 1615821.9 | 2441311 | 2867573 |
| APOBEC3A | P31941-2 | 0 | 0 | 0 | 0 | 0 |
| APOBEC3B | Q9UH17 | 0 | 0 | 0 | 0 | 19039.553 |
| APOC2 | P02655 | 0 | 0 | 0 | 0 | 0 |
| APOC3 | P02656 | 0 | 0 | 0 | 0 | 0 |
| APOD | P05090 | 0 | 0 | 0 | 0 | 0 |
| APOE | P02649 | 0 | 364318.22 | 252027.73 | 243292.34 | 0 |
| APOH | P02749 | 0 | 443518.7 | 315018.6 | 621368.8 | 168174 |
| APOL1 | O14791-2 | 0 | 0 | 0 | 0 | 0 |
| APOL4 | Q9BPW4-2 | 0 | 0 | 0 | 0 | 0 |
| APOM | O95445 | 0 | 0 | 0 | 0 | 0 |
| APOO | Q9BUR5 | 0 | 0 | 0 | 0 | 0 |

| Gene | ID | s1_16 | s2_21 | s2_22 | s2_23 | s3_31 |
|---|---|---|---|---|---|---|
| APOO | Q9BUR5-2 | 0 | 0 | 0 | 0 | 0 |
| APOOL | Q6UXV4 | 0 | 78741.25 | 67320.516 | 64789.184 | 59544.355 |
| APP | P05067-10 | 0 | 0 | 0 | 0 | 0 |
| APPL1 | Q9UKG1 | 89586.73 | 176154.7 | 157220.36 | 113096.56 | 87894.61 |
| APPL2 | Q8NEU8-3 | 181512.16 | 0 | 286139.88 | 0 | 0 |
| APRT | P07741 | 322264.505 | 582330 | 220124.48 | 440216.97 | 381154.4 |
| AQP1 | P29972 | 0 | 0 | 0 | 0 | 0 |
| AQP1 | P29972-2 | 0 | 0 | 48586.914 | 0 | 0 |
| AQP4 | P55087-2 | 0 | 0 | 0 | 0 | 0 |
| AQR | O60306 | 0 | 21242.758 | 109155.648 | 0 | 42891.5 |
| ARAF | P10398 | 0 | 0 | 0 | 0 | 0 |
| ARAP1 | Q96P48-1 | 0 | 0 | 92773.58 | 0 | 104444.27 |
| ARCN1 | P48444 | 987668.685 | 973005.75 | 1196874.8 | 921764.603 | 508949.536 |
| ARF3 | P61204 | 1913103.8 | 1386317.1 | 2963643.94 | 2586202.8 | 1721250.6 |
| ARF4 | P18085 | 2617894.06 | 1495864.9 | 3687094.13 | 3572235.8 | 2264734.8 |
| ARF5 | P84085 | 2167915.2 | 1372715.4 | 2841644 | 3035226.8 | 1790498 |
| ARF6 | P62330 | 227525.55 | 0 | 375663.34 | 216177.95 | 217528.27 |
| ARFGAP1 | Q8N6T3-3 | 0 | 0 | 0 | 0 | 0 |
| ARFGAP1 | Q8N6T3-2 | 0 | 0 | 0 | 0 | 0 |
| ARFGAP2 | Q8N6H7 | 36564.508 | 0 | 83782.83 | 146217.012 | 49478.875 |
| ARFGAP3 | Q9NP61-2 | 0 | 69686.33 | 111104.55 | 66399.35 | 0 |
| ARFGEF1 | Q9Y6D6 | 0 | 0 | 0 | 0 | 0 |
| ARFGEF2 | Q9Y6D5 | 0 | 0 | 0 | 0 | 0 |
| ARFIP1 | P53367-2 | 0 | 0 | 0 | 0 | 0 |
| ARFIP2 | P53365-2 | 0 | 0 | 0 | 0 | 0 |
| ARFRP1 | Q13795-2 | 0 | 0 | 0 | 0 | 0 |
| ARG1 | P05089-2 | 332681.34 | 0 | 0 | 0 | 121096.39 |
| ARHGAP1 | Q07960 | 632468.25 | 147685.6 | 947889.56 | 782696.8 | 532253.94 |
| ARHGAP17 | Q68EM7 | 0 | 0 | 170042.56 | 198282.44 | 172202.06 |
| ARHGAP17 | Q68EM7-2 | 0 | 0 | 0 | 0 | 0 |
| ARHGAP18 | Q8N392-2 | 0 | 0 | 0 | 0 | 0 |
| ARHGAP24 | Q8N264-2 | 0 | 0 | 0 | 0 | 0 |
| ARHGAP28 | Q9P2N2 | 0 | 0 | 76196.19 | 0 | 0 |
| ARHGAP35 | Q9NRY4 | 0 | 0 | 266396.16 | 0 | 0 |
| ARHGDIA | P52565 | 1864774.364 | 861955.75 | 1390181.2 | 1013467.25 | 1102248 |
| ARHGDIB | P52566 | 0 | 0 | 227854 | 312558 | 350071.06 |
| ARHGEF1 | Q92888-3 | 0 | 0 | 0 | 0 | 0 |
| ARHGEF1 | Q92888-2 | 0 | 0 | 0 | 0 | 0 |
| ARHGEF10 | O15013-4 | 0 | 0 | 0 | 0 | 0 |
| ARHGEF11 | O15085-2 | 0 | 0 | 0 | 0 | 0 |
| ARHGEF12 | Q9NZN5-2 | 0 | 0 | 0 | 0 | 46640.613 |
| ARHGEF18 | Q6ZSZ5-1 | 0 | 0 | 0 | 0 | 0 |
| ARHGEF2 | Q92974-2 | 41341.27 | 64149.81 | 65113.51 | 168244.025 | 158344.746 |

| Gene | ID | s1_16 | s2_21 | s2_22 | s2_23 | s3_31 |
|---|---|---|---|---|---|---|
| ARHGEF40 | Q8TER5-3 | 0 | 0 | 0 | 0 | 0 |
| ARHGEF6 | Q15052 | 0 | 0 | 43483.7 | 0 | 0 |
| ARHGEF6 | Q15052-2 | 0 | 0 | 0 | 0 | 0 |
| ARHGEF7 | Q14155-1 | 121248.4257 | 0 | 194213.73 | 247948.002 | 196821.33 |
| ARHGEF7 | Q14155-3 | 25530.342 | 0 | 0 | 47595.645 | 40429.754 |
| ARID1A | O14497-2 | 123593.3 | 0 | 112069.54 | 119669.15 | 93644.01 |
| ARID1A | O14497 | 156200.65 | 25530.873 | 0 | 22091.393 | 0 |
| ARID1B | Q8NFD5-2 | 96354.14 | 0 | 122125.73 | 0 | 0 |
| ARID3A | Q99856 | 0 | 0 | 0 | 0 | 0 |
| ARID3B | Q8IVW6-3 | 0 | 0 | 0 | 0 | 0 |
| ARIH1 | Q9Y4X5 | 0 | 0 | 0 | 0 | 0 |
| ARL1 | P40616-2 | 146307.45 | 138191.69 | 272772.88 | 262235.44 | 182034.69 |
| ARL1 | P40616 | 0 | 0 | 0 | 0 | 0 |
| ARL14EP | Q8N8R7 | 0 | 0 | 0 | 0 | 0 |
| ARL2 | P36404 | 203333.38 | 0 | 146138.88 | 0 | 82023.55 |
| ARL2 | P36404-2 | 0 | 0 | 0 | 0 | 0 |
| ARL2BP | Q9Y2Y0-2 | 186679.39 | 108026.51 | 53757.484 | 122616.06 | 0 |
| ARL3 | P36405 | 764670.9 | 170937 | 433656 | 457229.66 | 468569.94 |
| ARL6IP4 | Q66PJ3 | 0 | 0 | 0 | 0 | 0 |
| ARL6IP5 | O75915 | 308801.12 | 69030.54 | 290829 | 383953.333 | 470169.338 |
| ARL6IP6 | Q8N6S5 | 0 | 0 | 0 | 0 | 0 |
| ARL8A | Q96BM9 | 276330.66 | 0 | 259552.92 | 296987.53 | 0 |
| ARL8B | Q9NVJ2 | 271689 | 0 | 259134.03 | 302407.06 | 214986.95 |
| ARMC1 | Q9NVT9 | 0 | 0 | 0 | 87496.64 | 0 |
| ARMC10 | Q8N2F6-2 | 0 | 30082.87 | 33309.027 | 31085.592 | 0 |
| ARMC6 | Q6NXE6-2 | 84343.17 | 0 | 48683.805 | 96008.984 | 0 |
| ARMC8 | Q8IUR7-2 | 0 | 0 | 0 | 0 | 0 |
| ARMCX1 | Q9P291 | 0 | 0 | 0 | 0 | 8288.223 |
| ARMCX2 | Q7L311 | 0 | 25819.447 | 71366.773 | 125181.13 | 132350.97 |
| ARMCX3 | Q9UH62 | 0 | 0 | 45580.824 | 34455.11 | 47069.125 |
| ARMT1 | Q9H993 | 0 | 0 | 116379.27 | 269606.4 | 263427.06 |
| ARPC1A | Q92747 | 317749.44 | 167998.47 | 131124.12 | 265772.75 | 118663.67 |
| ARPC1B | O15143 | 0 | 372656.4 | 310285.16 | 118057.78 | 0 |
| ARPC2 | O15144 | 264039.08 | 893694.1 | 154621.08 | 187744.38 | 150093.78 |
| ARPC3 | O15145 | 524290.7 | 187526.58 | 149551.61 | 376478.97 | 262856.34 |
| ARPC4 | P59998-3 | 776655.56 | 665316.7 | 688361.06 | 759078.3 | 564949.1 |
| ARPC5 | O15511 | 0 | 550940.6 | 149195.92 | 201932.67 | 105462.86 |
| ARPC5 | O15511-2 | 0 | 0 | 0 | 0 | 0 |
| ARPC5L | Q9BPX5 | 134755.27 | 0 | 87727.414 | 191954.1 | 190681.16 |
| ARPIN | Q7Z6K5-2 | 0 | 0 | 0 | 0 | 0 |
| ARRB1 | P49407-2 | 77634.67 | 0 | 91108.38 | 0 | 62351.145 |
| ARSA | P15289-2 | 0 | 0 | 0 | 0 | 0 |
| ARSB | P15848 | 0 | 0 | 0 | 0 | 0 |

| Gene | ID | s1_16 | s2_21 | s2_22 | s2_23 | s3_31 |
|---|---|---|---|---|---|---|
| ARSK | Q6UWY0 | 0 | 0 | 0 | 0 | 0 |
| ART3 | Q13508 | 0 | 0 | 0 | 0 | 0 |
| ART3 | Q13508-2 | 0 | 0 | 0 | 0 | 0 |
| ARVCF | O00192-2 | 0 | 0 | 0 | 0 | 50652.773 |
| ARX | Q96QS3 | 0 | 0 | 0 | 0 | 0 |
| AS3MT | Q9HBK9-2 | 0 | 0 | 126941.734 | 0 | 0 |
| ASAH1 | Q13510-2 | 169213.19 | 0 | 414332 | 346307.62 | 272763.12 |
| ASAP1 | Q9ULH1-2 | 0 | 0 | 0 | 0 | 0 |
| ASAP2 | O43150-2 | 0 | 0 | 0 | 0 | 0 |
| ASAP3 | Q8TDY4-3 | 0 | 0 | 0 | 0 | 0 |
| ASB5 | Q8WWX0-2 | 0 | 0 | 0 | 0 | 0 |
| ASB9 | Q96DX5-2 | 0 | 0 | 0 | 0 | 0 |
| ASCC3 | Q8N3C0 | 0 | 0 | 0 | 0 | 0 |
| ASF1A | Q9Y294 | 248412.17 | 0 | 0 | 164672.42 | 0 |
| ASH2L | Q9UBL3 | 278354.38 | 0 | 594664.56 | 149629.6 | 0 |
| ASH2L | Q9UBL3-2 | 0 | 0 | 0 | 0 | 0 |
| ASMTL | O95671 | 257575.97 | 0 | 160780.33 | 254217.8 | 270048.03 |
| ASMTL | O95671-2 | 0 | 0 | 0 | 0 | 0 |
| ASNS | P08243-2 | 0 | 0 | 104568.45 | 0 | 0 |
| ASPA | P45381 | 0 | 0 | 0 | 0 | 0 |
| ASPH | Q12797-10 | 484048 | 593224.56 | 974686.52 | 926333.744 | 712518.28 |
| ASPH | Q12797-3 | 0 | 0 | 0 | 0 | 0 |
| ASPN | Q9BXN1 | 0 | 271747.75 | 431446.795 | 587656.11 | 320034.02 |
| ASPRV1 | Q53RT3 | 0 | 0 | 0 | 0 | 0 |
| ASPSCR1 | Q9BZE9-2 | 0 | 0 | 44821.13 | 0 | 0 |
| ASS1 | P00966 | 0 | 0 | 76910.17 | 101195.16 | 112856.78 |
| ATAD1 | Q8NBU5 | 0 | 0 | 0 | 0 | 0 |
| ATAD3A | Q9NVI7-2 | 69948.75 | 86114.64 | 95565.09 | 97964.65 | 87352.01 |
| ATAD3B | Q5T9A4 | 200662.61 | 80744.28 | 0 | 88091.06 | 65507.508 |
| ATF2 | P15336-2 | 0 | 0 | 0 | 0 | 0 |
| ATF7 | P17544-2 | 0 | 0 | 0 | 0 | 0 |
| ATF7IP | Q6VMQ6-2 | 0 | 0 | 0 | 0 | 0 |
| ATG16L1 | Q676U5-2 | 0 | 0 | 0 | 0 | 0 |
| ATG3 | Q9NT62 | 205948.17 | 90696.46 | 183037.48 | 0 | 0 |
| ATG4A | Q8WYN0-2 | 0 | 0 | 0 | 0 | 0 |
| ATG4B | Q9Y4P1-2 | 240799.84 | 0 | 129987.734 | 173974.42 | 0 |
| ATG5 | Q9H1Y0 | 0 | 0 | 0 | 0 | 0 |
| ATG7 | O95352 | 0 | 0 | 72998.41 | 0 | 0 |
| ATG7 | O95352-2 | 0 | 0 | 0 | 0 | 0 |
| ATG9A | Q7Z3C6 | 0 | 0 | 0 | 0 | 0 |
| ATIC | P31939 | 951951.594 | 202927.3 | 608545 | 658192.2 | 403115.9 |
| ATIC | P31939-2 | 19907.654 | 0 | 0 | 0 | 0 |
| ATL2 | Q8NHH9-2 | 0 | 0 | 0 | 0 | 69332.52 |

| Gene | ID | s1_16 | s2_21 | s2_22 | s2_23 | s3_31 |
|---|---|---|---|---|---|---|
| ATL3 | Q6DD88 | 129059.13 | 123395.786 | 246956.246 | 279019.332 | 161117.186 |
| ATM | Q13315 | 0 | 0 | 0 | 0 | 0 |
| ATOX1 | O00244 | 0 | 0 | 86626.79 | 0 | 0 |
| ATP11C | Q8NB49-2 | 0 | 0 | 0 | 0 | 0 |
| ATP12A | P54707-2 | 0 | 422298 | 170112.98 | 0 | 0 |
| ATP13A1 | Q9HD20 | 0 | 51378.184 | 49355.15 | 40070.434 | 39141.367 |
| ATP1A1 | P05023-3 | 173503.36 | 488423.915 | 365462.486 | 270854.922 | 155553.371 |
| ATP1A2 | P50993 | 186792.19 | 499104.14 | 458832.048 | 297775.256 | 108862.68 |
| ATP1A4 | Q13733 | 135974.9 | 468875.2 | 239701.19 | 234388.81 | 120961.695 |
| ATP1B1 | P05026-2 | 0 | 22992.678 | 186858.964 | 160811.31 | 153738.137 |
| ATP1B3 | P54709 | 0 | 0 | 217448.02 | 23856.33 | 0 |
| ATP1B4 | Q9UN42-2 | 0 | 0 | 24692.662 | 119715.573 | 148127.17 |
| ATP2A1 | O14983-2 | 313457.88 | 883070.25 | 731284.44 | 705464.6 | 541701.3 |
| ATP2A1 | O14983 | 172738.14 | 310079.03 | 326267.1 | 347893.34 | 476394.34 |
| ATP2A2 | P16615-2 | 351849.77 | 1206590.48 | 1394176.87 | 1485855.37 | 1425924.09 |
| ATP2A2 | P16615-3 | 87424.87 | 232206.42 | 292248.97 | 362076.47 | 381339.03 |
| ATP2A3 | Q93084-2 | 0 | 1797159.37 | 1753805.96 | 1060620.54 | 852789.02 |
| ATP2B1 | P20020-1 | 0 | 296115.886 | 358662.21 | 374366.742 | 265320.71 |
| ATP2B4 | P23634-6 | 224921.5 | 211763.36 | 325598.5 | 394901.88 | 215385.92 |
| ATP2B4 | P23634-2 | 0 | 51679.66 | 64408.637 | 46647.367 | 43384.11 |
| ATP2C1 | P98194-2 | 0 | 0 | 34584.023 | 26875.31 | 21235.94 |
| ATP4A | P20648 | 0 | 219873.77 | 244426 | 0 | 0 |
| ATP5F1A | P25705 | 4399346.877 | 1701829.341 | 3621962.86 | 4025385.627 | 3254347.34 |
| ATP5F1B | P06576 | 5880350.57 | 4145671.45 | 6358539.44 | 4942673.6 | 3204298.575 |
| ATP5F1C | P36542 | 532169.7 | 453412.53 | 419290.1 | 369991.94 | 219623.08 |
| ATP5F1C | P36542-2 | 168347.11 | 155080.3 | 115906.375 | 82902.66 | 0 |
| ATP5F1D | P30049 | 139974.67 | 865601.94 | 900134.56 | 0 | 70766.16 |
| ATP5F1E | P56381 | 0 | 0 | 0 | 0 | 0 |
| ATP5MC1 | P05496 | 0 | 0 | 0 | 0 | 0 |
| ATP5MD | Q96IX5 | 0 | 0 | 0 | 0 | 0 |
| ATP5ME | P56385 | 78129.305 | 0 | 0 | 0 | 0 |
| ATP5MF | P56134-2 | 35060.258 | 292026.91 | 624872.09 | 57135.83 | 0 |
| ATP5MF | P56134-3 | 0 | 0 | 0 | 0 | 0 |
| ATP5MG | O75964 | 0 | 0 | 0 | 0 | 0 |
| ATP5MPL | P56378 | 0 | 0 | 0 | 0 | 0 |
| ATP5PB | P24539 | 162013.25 | 96409.86 | 229050.11 | 220457.77 | 241530.644 |
| ATP5PD | O75947 | 752150.114 | 551122.01 | 849182.97 | 519338.33 | 480250.07 |
| ATP5PF | P18859-2 | 171569.89 | 112547.81 | 0 | 0 | 0 |
| ATP5PO | P48047 | 734569.304 | 444566.5 | 592655.04 | 480154.83 | 382358.84 |
| ATP6AP1 | Q15904 | 0 | 24017.264 | 31806.693 | 27136.197 | 0 |
| ATP6AP2 | O75787-2 | 0 | 27806.807 | 32317.238 | 25618.877 | 0 |
| ATP6V0A1 | Q93050-1 | 0 | 0 | 50011.273 | 0 | 0 |
| ATP6V0A2 | Q9Y487 | 0 | 0 | 0 | 0 | 0 |

| Gene | ID | s1_16 | s2_21 | s2_22 | s2_23 | s3_31 |
| --- | --- | --- | --- | --- | --- | --- |
| ATP6V0C | P27449 | 0 | 0 | 0 | 0 | 0 |
| ATP6V0D1 | P61421 | 129200.58 | 0 | 143317.114 | 173571.851 | 104367.54 |
| ATP6V1A | P38606 | 227620.81 | 427305.25 | 239912 | 206766.84 | 196844.88 |
| ATP6V1A | P38606-2 | 0 | 0 | 0 | 0 | 0 |
| ATP6V1B1 | P15313 | 0 | 0 | 0 | 0 | 0 |
| ATP6V1B2 | P21281 | 497836.91 | 228473.95 | 221291.2 | 222682.9 | 134223.9 |
| ATP6V1C1 | P21283 | 0 | 0 | 0 | 0 | 0 |
| ATP6V1D | Q9Y5K8 | 0 | 0 | 0 | 0 | 0 |
| ATP6V1E1 | P36543 | 188895.33 | 92390.125 | 278246.03 | 149085.14 | 0 |
| ATP6V1E1 | P36543-2 | 0 | 0 | 0 | 0 | 0 |
| ATP6V1F | Q16864-2 | 0 | 0 | 0 | 0 | 0 |
| ATP6V1G1 | O75348 | 0 | 0 | 0 | 0 | 0 |
| ATP6V1H | Q9UI12-2 | 159322.86 | 0 | 0 | 227747.86 | 147803.02 |
| ATP9A | O75110 | 0 | 31341.283 | 26644.506 | 0 | 0 |
| ATPAF1 | Q5TC12-2 | 0 | 0 | 40441.16 | 0 | 0 |
| ATPAF2 | Q8N5M1 | 0 | 0 | 0 | 0 | 25769.129 |
| ATR | Q13535-2 | 0 | 0 | 0 | 0 | 0 |
| ATRX | P46100-3 | 0 | 0 | 111062.4 | 36919.453 | 0 |
| ATRX | P46100-2 | 0 | 0 | 0 | 0 | 0 |
| ATXN10 | Q9UBB4 | 187966.62 | 479756.16 | 257032.4 | 193665.47 | 92340.22 |
| ATXN10 | Q9UBB4-2 | 0 | 0 | 0 | 0 | 0 |
| ATXN2 | Q99700-2 | 0 | 0 | 127305.76 | 54889.164 | 55538.855 |
| ATXN2L | Q8WWM7-2 | 0 | 383808.06 | 306662.94 | 0 | 0 |
| ATXN7 | O15265-2 | 0 | 0 | 0 | 0 | 0 |
| ATXN7L3B | Q96GX2 | 0 | 0 | 0 | 0 | 0 |
| AUTS2 | Q8WXX7-2 | 0 | 0 | 0 | 0 | 0 |
| AVEN | Q9NQS1 | 0 | 0 | 0 | 0 | 0 |
| AVIL | O75366-2 | 0 | 0 | 0 | 0 | 0 |
| AZGP1 | P25311 | 0 | 0 | 0 | 0 | 0 |
| AZU1 | P20160 | 0 | 0 | 0 | 0 | 0 |
| B2M | P61769 | 0 | 0 | 0 | 272679.53 | 147880.83 |
| B3GALNT1 | O75752 | 0 | 0 | 0 | 0 | 0 |
| B3GALT6 | Q96L58 | 0 | 0 | 0 | 0 | 0 |
| B3GAT3 | O94766-2 | 0 | 0 | 0 | 0 | 0 |
| B3GLCT | Q6Y288 | 331131.6 | 64611.812 | 235395.72 | 284573.12 | 130748.164 |
| B4GALT1 | P15291-2 | 0 | 0 | 0 | 0 | 0 |
| BABAM1 | Q9NWV8 | 0 | 0 | 0 | 0 | 0 |
| BABAM1 | Q9NWV8-3 | 0 | 0 | 0 | 0 | 0 |
| BABAM2 | Q9NXR7 | 0 | 0 | 0 | 0 | 0 |
| BABAM2 | Q9NXR7-1 | 0 | 0 | 0 | 0 | 0 |
| BAG1 | Q99933-3 | 70234.98 | 0 | 62056.26 | 0 | 68848.05 |
| BAG2 | O95816 | 0 | 0 | 0 | 76303.59 | 75992.62 |
| BAG3 | O95817 | 0 | 0 | 0 | 0 | 0 |

| Gene | ID | s1_16 | s2_21 | s2_22 | s2_23 | s3_31 |
| --- | --- | --- | --- | --- | --- | --- |
| BAG4 | O95429-2 | 0 | 0 | 0 | 0 | 0 |
| BAG5 | Q9UL15-2 | 132041.81 | 0 | 94859.75 | 0 | 0 |
| BAG6 | P46379-2 | 163988.36 | 0 | 114147 | 151069.92 | 87988.15 |
| BAK1 | Q16611 | 0 | 0 | 0 | 0 | 0 |
| BANF1 | O75531 | 3265570.23 | 387629.06 | 857922.44 | 1334083.2 | 679176.75 |
| BAP18 | Q8IXM2-3 | 230235.89 | 316902.12 | 302811.28 | 0 | 0 |
| BASP1 | P80723 | 280868.88 | 251765.98 | 277266.12 | 0 | 0 |
| BAX | Q07812-2 | 164263.86 | 193143 | 207855.44 | 134285.64 | 0 |
| BAZ1B | Q9UIG0-2 | 215035.875 | 273952.72 | 135513.11 | 131640.83 | 0 |
| BBS5 | Q8N3I7 | 0 | 0 | 0 | 0 | 0 |
| BCAM | P50895 | 0 | 1106818.1 | 125278.75 | 274733.16 | 184970.61 |
| BCAP31 | P51572-2 | 801468.323 | 298715.292 | 517608.78 | 621351.86 | 472808.42 |
| BCAR1 | P56945-3 | 0 | 0 | 0 | 0 | 0 |
| BCAS2 | O75934 | 441918.94 | 253022.83 | 249563.16 | 172914.3 | 0 |
| BCAS3 | Q9H6U6-2 | 0 | 0 | 0 | 0 | 0 |
| BCAT1 | P54687-5 | 366442.25 | 149819.3 | 252025.06 | 361444.9 | 179566.38 |
| BCAT1 | P54687-2 | 0 | 0 | 0 | 0 | 0 |
| BCAT2 | O15382 | 0 | 0 | 91744.766 | 139737.5 | 0 |
| BCCIP | Q9P287-3 | 535802.75 | 0 | 344184.16 | 319806.22 | 0 |
| BCHE | P06276 | 0 | 0 | 220155.84 | 194556.23 | 0 |
| BCKDHA | P12694 | 0 | 0 | 71595 | 0 | 0 |
| BCKDHA | P12694-2 | 0 | 0 | 0 | 0 | 0 |
| BCKDHB | P21953 | 0 | 0 | 55800.082 | 0 | 0 |
| BCKDK | O14874-2 | 0 | 0 | 0 | 0 | 0 |
| BCL11A | Q9H165-6 | 0 | 0 | 0 | 0 | 0 |
| BCL11A | Q9H165 | 30184.047 | 0 | 0 | 0 | 0 |
| BCL11B | Q9C0K0-2 | 0 | 0 | 0 | 0 | 0 |
| BCL2 | P10415-2 | 0 | 0 | 0 | 0 | 0 |
| BCL2L13 | Q9BXK5 | 0 | 0 | 71103.43 | 96113.625 | 160045.995 |
| BCL7C | Q8WUZ0 | 0 | 0 | 0 | 0 | 0 |
| BCL9 | O00512 | 0 | 0 | 0 | 0 | 0 |
| BCL9L | Q86UU0-2 | 0 | 0 | 0 | 0 | 0 |
| BCLAF1 | Q9NYF8-2 | 0 | 348047.25 | 270635.94 | 0 | 0 |
| BCS1L | Q9Y276 | 0 | 0 | 0 | 0 | 0 |
| BDH1 | Q02338 | 0 | 0 | 0 | 0 | 0 |
| BDH2 | Q9BUT1 | 201698.39 | 270330 | 64431.95 | 80651.47 | 93783.945 |
| BEND5 | Q7L4P6-2 | 0 | 0 | 0 | 0 | 0 |
| BET1 | O15155 | 0 | 60997.797 | 80219.16 | 55089.676 | 45821.53 |
| BET1L | Q9NYM9 | 0 | 0 | 0 | 0 | 0 |
| BGLAP | P02818 | 0 | 0 | 0 | 0 | 0 |
| BGN | P21810 | 377699.723 | 486366.064 | 502664.97 | 814710.266 | 349349.694 |
| BICD2 | Q8TD16-2 | 0 | 0 | 76733.25 | 0 | 0 |
| BICRA | Q9NZM4-2 | 0 | 0 | 0 | 0 | 0 |

| Gene | ID | s1_16 | s2_21 | s2_22 | s2_23 | s3_31 |
|---|---|---|---|---|---|---|
| BID | P55957 | 0 | 0 | 59087.04 | 147676.92 | 139386.52 |
| BIN1 | O00499-3 | 431838.905 | 627393.56 | 1166973 | 1707460.1 | 1593256.9 |
| BIN1 | O00499-10 | 0 | 0 | 0 | 0 | 0 |
| BIRC6 | Q9NR09 | 0 | 0 | 0 | 0 | 0 |
| BLMH | Q13867 | 406633.097 | 414449.97 | 247387.2 | 250245.97 | 261236.25 |
| BLOC1S2 | Q6QNY1-2 | 0 | 0 | 0 | 0 | 0 |
| BLOC1S5 | Q8TDH9-2 | 0 | 0 | 0 | 0 | 0 |
| BLOC1S6 | Q9UL45 | 0 | 0 | 0 | 0 | 0 |
| BLVRA | P53004 | 272723.4 | 230116.78 | 483740.16 | 224079.2 | 88376 |
| BLVRB | P30043 | 736481.4 | 422466.53 | 2142564.2 | 1553136.4 | 2637228.95 |
| BMI1 | P35226 | 0 | 0 | 0 | 0 | 0 |
| BMP2K | Q9NSY1 | 0 | 0 | 0 | 0 | 0 |
| BMS1 | Q14692 | 0 | 0 | 0 | 0 | 0 |
| BNIP1 | Q12981-1 | 0 | 0 | 0 | 0 | 0 |
| BOC | Q9BWV1-2 | 0 | 0 | 0 | 0 | 0 |
| BOD1L1 | Q8NFC6 | 0 | 0 | 0 | 0 | 0 |
| BOLA2 | Q9H3K6 | 0 | 0 | 0 | 0 | 0 |
| BOP1 | Q14137-2 | 0 | 0 | 0 | 0 | 0 |
| BPGM | P07738 | 0 | 0 | 103851.98 | 121927.86 | 93233.55 |
| BPHL | Q86WA6-2 | 0 | 155670.42 | 189805.3 | 0 | 0 |
| BPI | P17213 | 0 | 0 | 0 | 0 | 0 |
| BPNT1 | O95861-2 | 208542.72 | 45909.703 | 375901.12 | 173385.75 | 0 |
| BPNT2 | Q9NX62 | 0 | 35827.176 | 252847.88 | 194532.692 | 93562.6 |
| BPTF | Q12830-2 | 42389.773 | 0 | 0 | 0 | 0 |
| BRAT1 | Q6PJG6 | 0 | 0 | 0 | 0 | 0 |
| BRCC3 | P46736-2 | 0 | 0 | 0 | 0 | 0 |
| BRD3 | Q15059 | 56455.402 | 263591.25 | 200265.77 | 218928.08 | 0 |
| BRD4 | O60885 | 57458.64 | 0 | 225055.81 | 0 | 0 |
| BRD4 | O60885-2 | 0 | 0 | 0 | 0 | 0 |
| BRD7 | Q9NPI1-2 | 0 | 0 | 67493.64 | 0 | 0 |
| BRD9 | Q9H8M2 | 0 | 0 | 0 | 0 | 0 |
| BRF1 | Q92994-3 | 0 | 0 | 0 | 0 | 0 |
| BRF1 | Q92994-2 | 0 | 0 | 0 | 0 | 0 |
| BRI3BP | Q8WY22 | 0 | 0 | 0 | 0 | 0 |
| BRIX1 | Q8TDN6 | 0 | 0 | 52649.707 | 0 | 60019.445 |
| BRMS1 | Q9HCU9 | 0 | 0 | 0 | 0 | 0 |
| BRMS1L | Q5PSV4-2 | 0 | 0 | 0 | 0 | 0 |
| BROX | Q5VW32-2 | 0 | 0 | 146478.7 | 155609.83 | 0 |
| BSCL2 | Q96G97 | 0 | 0 | 0 | 0 | 0 |
| BSG | P35613-2 | 0 | 273430.06 | 127068.5 | 159686.1 | 0 |
| BSN | Q9UPA5 | 0 | 0 | 0 | 0 | 0 |
| BST2 | Q10589-2 | 0 | 0 | 0 | 0 | 0 |
| BTAF1 | O14981 | 0 | 0 | 0 | 0 | 0 |

| Gene | ID | s1_16 | s2_21 | s2_22 | s2_23 | s3_31 |
|---|---|---|---|---|---|---|
| BTD | P43251-2 | 0 | 0 | 0 | 0 | 0 |
| BTF3 | P20290-2 | 980114.66 | 349493.62 | 743099.4 | 843402.484 | 370410.15 |
| BTF3L4 | Q96K17 | 485607.75 | 0 | 367963.62 | 507334.6 | 405625.53 |
| BUB3 | O43684-2 | 344224.038 | 607179 | 533267.06 | 144634.23 | 0 |
| BUD23 | O43709-3 | 0 | 0 | 0 | 0 | 0 |
| BUD31 | P41223-2 | 0 | 0 | 58986.86 | 0 | 0 |
| BYSL | Q13895 | 0 | 0 | 0 | 0 | 0 |
| BZW1 | Q7L1Q6-3 | 0 | 315237.62 | 180030.66 | 138833.33 | 110730.414 |
| BZW2 | Q9Y6E2 | 281183 | 216531.38 | 311667.66 | 419697.56 | 380295.22 |
| C11orf54 | Q9H0W9-2 | 109258.3 | 76672.38 | 183425.53 | 168250.89 | 168950.17 |
| C11orf68 | Q9H3H3 | 0 | 157633 | 136525.31 | 95060.305 | 0 |
| C11orf95 | C9JLR9 | 0 | 0 | 0 | 0 | 0 |
| C12orf57 | Q99622 | 126497.95 | 0 | 36954.145 | 0 | 0 |
| C17orf75 | Q9HAS0 | 0 | 0 | 0 | 0 | 0 |
| C19orf25 | Q9UFG5-2 | 0 | 0 | 0 | 0 | 0 |
| C1orf174 | Q8IYL3 | 0 | 0 | 0 | 0 | 0 |
| C1QA | P02745 | 0 | 0 | 0 | 0 | 0 |
| C1QB | P02746 | 99512.52 | 0 | 127708.47 | 121956.85 | 30423.613 |
| C1QBP | Q07021 | 2412561.28 | 568362.637 | 1868207.9 | 1590918.15 | 1133238.82 |
| C1QC | P02747 | 0 | 0 | 219971.6 | 0 | 0 |
| C1QTNF3 | Q9BXJ4-2 | 0 | 0 | 0 | 0 | 0 |
| C1R | P00736 | 0 | 0 | 0 | 118023.82 | 85872.07 |
| C1S | P09871 | 0 | 0 | 0 | 115897.76 | 66668.71 |
| C2 | P06681-3 | 0 | 0 | 0 | 0 | 0 |
| C20orf27 | Q9GZN8-2 | 0 | 0 | 0 | 0 | 0 |
| C2CD5 | Q86YS7-3 | 0 | 0 | 79202.77 | 0 | 0 |
| C2orf49 | Q9BVC5-2 | 0 | 0 | 0 | 0 | 0 |
| C3 | P01024 | 0 | 0 | 214071.72 | 441051.373 | 445683.63 |
| C3orf38 | Q5JPI3-2 | 0 | 0 | 0 | 0 | 0 |
| C4A | P0C0L4 | 0 | 0 | 75198.74 | 146623.52 | 290756.1 |
| C4A | P0C0L4-2 | 0 | 0 | 52535.758 | 0 | 0 |
| C4B | P0C0L5 | 0 | 0 | 75198.74 | 146623.52 | 290756.1 |
| C4BPA | P04003 | 0 | 0 | 0 | 0 | 0 |
| C4BPB | P20851-2 | 0 | 0 | 0 | 0 | 0 |
| C4orf46 | Q504U0 | 0 | 0 | 0 | 0 | 0 |
| C4orf54 | D6RIA3 | 0 | 0 | 0 | 0 | 0 |
| C5 | P01031 | 0 | 0 | 0 | 111015.35 | 108133.49 |
| C5orf24 | Q7Z6I8 | 0 | 0 | 0 | 0 | 0 |
| C5orf24 | Q7Z6I8-2 | 0 | 0 | 0 | 0 | 0 |
| C5orf51 | A6NDU8 | 0 | 0 | 0 | 0 | 0 |
| C6 | P13671 | 0 | 0 | 0 | 0 | 0 |
| C6orf120 | Q7Z4R8 | 0 | 0 | 0 | 0 | 0 |
| C6orf136 | Q5SQH8-2 | 0 | 0 | 0 | 0 | 0 |

| Gene | ID | s1_16 | s2_21 | s2_22 | s2_23 | s3_31 |
|---|---|---|---|---|---|---|
| C7 | P10643 | 0 | 0 | 0 | 0 | 0 |
| C7orf26 | Q96N11-2 | 0 | 0 | 0 | 0 | 0 |
| C7orf50 | Q9BRJ6 | 0 | 269808.28 | 133871.81 | 0 | 0 |
| C8A | P07357 | 0 | 0 | 0 | 0 | 0 |
| C8B | P07358 | 0 | 0 | 0 | 0 | 0 |
| C8orf33 | Q9H7E9-2 | 0 | 0 | 0 | 0 | 0 |
| C8orf82 | Q6P1X6 | 0 | 0 | 20962.434 | 0 | 0 |
| C9 | P02748 | 0 | 0 | 0 | 0 | 0 |
| C9orf64 | Q5T6V5 | 199587.48 | 0 | 315145.84 | 267044.06 | 252959.5 |
| C9orf78 | Q9NZ63 | 0 | 0 | 0 | 0 | 0 |
| CA1 | P00915 | 0 | 0 | 2046349.5 | 205145.55 | 159272.88 |
| CA2 | P00918 | 321164.22 | 0 | 2198811.2 | 0 | 999748.3 |
| CA3 | P07451 | 363109.47 | 386120.47 | 577351.25 | 1496947.8 | 4535766 |
| CAAP1 | Q9H8G2 | 0 | 0 | 0 | 0 | 0 |
| CAB39 | Q9Y376 | 162480.84 | 112247.39 | 111423.19 | 125443.93 | 86084.805 |
| CAB39L | Q9H9S4 | 0 | 98330.3 | 285332.16 | 0 | 0 |
| CACNA1I | Q9P0X4-2 | 0 | 0 | 0 | 0 | 0 |
| CACNA1S | Q13698 | 0 | 0 | 0 | 0 | 21052.49 |
| CACNA2D1 | P54289-5 | 0 | 302838.44 | 205842.73 | 193066.8 | 140779.88 |
| CACNA2D1 | P54289-2 | 0 | 0 | 0 | 0 | 0 |
| CACNA2D1 | P54289 | 0 | 28969.89 | 35901.89 | 33408.664 | 39456.676 |
| CACNA2D2 | Q9NY47-2 | 0 | 0 | 0 | 0 | 0 |
| CACNB1 | Q02641-2 | 0 | 0 | 0 | 0 | 0 |
| CACNG1 | Q06432 | 0 | 0 | 0 | 0 | 0 |
| CACTIN | Q8WUQ7-2 | 0 | 0 | 0 | 0 | 0 |
| CACYBP | Q9HB71 | 751243.33 | 267029.78 | 410497.84 | 279216.12 | 229303.62 |
| CACYBP | Q9HB71-3 | 0 | 0 | 0 | 0 | 0 |
| CAD | P27708 | 170729.9 | 375555.686 | 401199.033 | 367718.913 | 295271.878 |
| CADM1 | Q9BY67-3 | 250050.7 | 0 | 204030.3 | 0 | 0 |
| CADM1 | Q9BY67-2 | 0 | 33364.477 | 30850.951 | 0 | 0 |
| CADM4 | Q8NFZ8 | 82775.445 | 0 | 37787.4 | 0 | 0 |
| CALCRL | Q16602 | 0 | 0 | 0 | 0 | 0 |
| CALD1 | Q05682 | 467169.75 | 1876757.8 | 1252576.8 | 520105.78 | 137207.28 |
| CALD1 | Q05682-5 | 467169.75 | 1876757.8 | 1252576.8 | 520105.78 | 137207.28 |
| CALD1 | Q05682-4 | 162320.73 | 0 | 0 | 42569.566 | 0 |
| CALD1 | Q05682-2 | 0 | 0 | 0 | 0 | 0 |
| CALM1 | P0DP23 | 4310862.808 | 2831221.336 | 6850875.5 | 2714429.005 | 1557736.42 |
| CALML3 | P27482 | 0 | 323066.9 | 128593.164 | 0 | 0 |
| CALML5 | Q9NZT1 | 451875.423 | 0 | 33087.445 | 0 | 0 |
| CALR | P27797 | 7160956.52 | 1961301.69 | 3305342.2 | 3700597.7 | 3097190.238 |
| CALU | O43852-2 | 1141783 | 770712.4 | 1618183.5 | 1448911.5 | 699488.44 |
| CALU | O43852-3 | 1147622.522 | 786306.06 | 1654855.4 | 1510984.088 | 711716.3 |
| CAMK1D | Q8IU85 | 0 | 0 | 0 | 0 | 0 |

| Gene | ID | s1_16 | s2_21 | s2_22 | s2_23 | s3_31 |
|---|---|---|---|---|---|---|
| CAMK2A | Q9UQM7 | 0 | 0 | 47530.184 | 0 | 0 |
| CAMK2A | Q9UQM7-2 | 99867.91 | 51860.797 | 85379.766 | 0 | 63319.388 |
| CAMK2B | Q13554-2 | 0 | 0 | 0 | 0 | 0 |
| CAMK2B | Q13554 | 104056.76 | 54972.836 | 83693.445 | 0 | 0 |
| CAMK2D | Q13557-10 | 306640.72 | 191592.1 | 315926.72 | 487195.28 | 394453.56 |
| CAMK2D | Q13557-3 | 384778.32 | 283284.584 | 400339.66 | 608891.444 | 563870.34 |
| CAMK2D | Q13557-11 | 78137.6 | 91692.484 | 122607.3 | 121696.164 | 204535.1 |
| CAMK2G | Q13555-10 | 0 | 0 | 68502.61 | 87942.2 | 77820.43 |
| CAMK2G | Q13555-11 | 116420.734 | 85837.12 | 101205.47 | 55611.91 | 74504.695 |
| CAMK4 | Q16566 | 0 | 0 | 0 | 0 | 0 |
| CAMKK2 | Q96RR4-2 | 0 | 0 | 0 | 0 | 0 |
| CAMLG | P49069 | 0 | 0 | 0 | 0 | 0 |
| CAMP | P49913 | 0 | 0 | 0 | 0 | 0 |
| CAND1 | Q86VP6 | 1145388.1 | 453273.01 | 1051870.13 | 838573.462 | 750182.595 |
| CAND1 | Q86VP6-2 | 0 | 0 | 0 | 0 | 0 |
| CAND2 | O75155 | 0 | 0 | 56977.66 | 0 | 79639.266 |
| CANT1 | Q8WVQ1-3 | 0 | 0 | 0 | 0 | 0 |
| CANX | P27824-2 | 2596857.476 | 756882.18 | 2510232.86 | 1419441.61 | 1355643.36 |
| CAP1 | Q01518 | 791760.88 | 1279531.81 | 640544.5 | 672263.033 | 652340.4 |
| CAP2 | P40123 | 253570.014 | 649453.2 | 500534.025 | 504494.72 | 192546.28 |
| CAP2 | P40123-2 | 0 | 0 | 0 | 0 | 0 |
| CAPG | P40121 | 442310.025 | 352599.12 | 393298.34 | 345518.2 | 208873.27 |
| CAPN1 | P07384 | 261681.61 | 776381.275 | 291529.1 | 426681.05 | 397914.49 |
| CAPN2 | P17655 | 198487.31 | 903353.365 | 327444.154 | 406118.7 | 314412.78 |
| CAPN2 | P17655-2 | 0 | 0 | 0 | 0 | 0 |
| CAPN3 | P20807 | 0 | 0 | 0 | 0 | 129012.57 |
| CAPN3 | P20807-2 | 0 | 0 | 0 | 0 | 0 |
| CAPN5 | O15484 | 0 | 0 | 67460.85 | 0 | 87592.68 |
| CAPN6 | Q9Y6Q1 | 0 | 0 | 141914.414 | 204687.512 | 131921.86 |
| CAPNS1 | P04632 | 513901.03 | 200763.11 | 660524.3 | 688321.2 | 912553.9 |
| CAPNS2 | Q96L46 | 0 | 0 | 0 | 0 | 0 |
| CAPRIN1 | Q14444-2 | 445025.8 | 920847.7 | 251376.83 | 330946.43 | 243406.04 |
| CAPZA1 | P52907 | 2789113.25 | 1068702.76 | 1687668.463 | 997634.38 | 457787.764 |
| CAPZA2 | P47755 | 1172521.03 | 864608.76 | 1274769.78 | 913356.1 | 462503.503 |
| CAPZB | P47756 | 317417.56 | 713393.1 | 537357.4 | 259823.55 | 82804.3 |
| CAPZB | P47756-2 | 217461.42 | 718535.06 | 538114.2 | 259823.55 | 82804.3 |
| CARD19 | Q96LW7-2 | 0 | 0 | 0 | 0 | 0 |
| CARHSP1 | Q9Y2V2 | 1341824.2 | 712779.1 | 341270.66 | 255574.36 | 114453.69 |
| CARM1 | Q86X55-1 | 380499.528 | 232499.06 | 366296.413 | 518848.538 | 308406.646 |
| CARNS1 | A5YM72-3 | 0 | 0 | 0 | 0 | 0 |
| CARS1 | P49589-2 | 67926.38 | 174069.31 | 110865.49 | 121704.68 | 76553.03 |
| CASD1 | Q96PB1 | 0 | 0 | 0 | 0 | 0 |
| CASK | O14936-3 | 0 | 0 | 75509.805 | 105370.44 | 114211.53 |

| Gene | ID | s1_16 | s2_21 | s2_22 | s2_23 | s3_31 |
|---|---|---|---|---|---|---|
| CASK | O14936-2 | 0 | 0 | 0 | 0 | 0 |
| CASP1 | P29466-2 | 0 | 0 | 0 | 0 | 0 |
| CASP14 | P31944 | 169057.77 | 0 | 0 | 0 | 0 |
| CASP3 | P42574 | 145540.78 | 0 | 169957.56 | 174296.22 | 108367.66 |
| CASP6 | P55212 | 133422.55 | 0 | 130071.64 | 0 | 0 |
| CASP7 | P55210-3 | 0 | 0 | 0 | 0 | 0 |
| CASQ1 | P31415 | 143347.9 | 0 | 0 | 215937.05 | 383189.28 |
| CASQ2 | O14958 | 0 | 457587.78 | 767050.5 | 1224646.4 | 1738783.6 |
| CAST | P20810-2 | 163872.66 | 116787.47 | 229091.92 | 205357.42 | 145872.89 |
| CAST | P20810-6 | 163642 | 116623.086 | 228769.48 | 205068.38 | 145667.58 |
| CAST | P20810-10 | 0 | 0 | 0 | 0 | 0 |
| CASTOR2 | A6NHX0 | 94125.4 | 0 | 35945.465 | 0 | 0 |
| CAT | P04040 | 550571.6 | 654073.5 | 751109.5 | 388557.12 | 555480.6 |
| CATSPERE | Q5SY80-2 | 0 | 0 | 0 | 0 | 0 |
| CAV1 | Q03135 | 0 | 138452.28 | 193201.176 | 185350.97 | 250098.95 |
| CAV2 | P51636-2 | 0 | 0 | 0 | 0 | 0 |
| CAV3 | P56539 | 0 | 0 | 34406.766 | 48336.21 | 40040.547 |
| CAVIN1 | Q6NZI2 | 0 | 410823.99 | 479827.54 | 693087.69 | 576629.71 |
| CAVIN2 | O95810 | 0 | 97139.625 | 138690.52 | 161350.92 | 363253.19 |
| CAVIN3 | Q969G5 | 0 | 0 | 0 | 0 | 0 |
| CAVIN4 | Q5BKX8 | 0 | 0 | 0 | 119743.4 | 237300.56 |
| CBFB | Q13951-2 | 0 | 0 | 0 | 0 | 0 |
| CBLL1 | Q75N03-2 | 0 | 0 | 0 | 0 | 0 |
| CBR1 | P16152 | 510675.206 | 375918.53 | 620015.5 | 374951.88 | 201997.9 |
| CBR3 | O75828 | 0 | 405810.34 | 459836.6 | 125850.734 | 0 |
| CBR4 | Q8N4T8 | 0 | 0 | 0 | 0 | 0 |
| CBSL | P0DN79 | 87108.52 | 0 | 0 | 0 | 0 |
| CBWD6 | Q4V339 | 0 | 0 | 0 | 0 | 0 |
| CBX1 | P83916 | 7674228.45 | 1154920.97 | 1930890.2 | 1841146.8 | 1067586.29 |
| CBX2 | Q14781 | 0 | 0 | 0 | 0 | 0 |
| CBX3 | Q13185 | 6795740.16 | 1107211.66 | 1700038.4 | 1787127.65 | 1021777.72 |
| CBX5 | P45973 | 2119258.385 | 836850.885 | 661496.2 | 885180.97 | 335072.19 |
| CBX8 | Q9HC52 | 0 | 0 | 0 | 0 | 0 |
| CC2D1A | Q6P1N0-2 | 0 | 0 | 0 | 0 | 0 |
| CC2D1B | Q5T0F9-2 | 0 | 0 | 0 | 0 | 0 |
| CCAR1 | Q8IX12-2 | 88335.79 | 321917.57 | 301652.553 | 148893.25 | 51435.176 |
| CCAR2 | Q8N163 | 561361.843 | 480163.78 | 597457.31 | 478634.33 | 281287.874 |
| CCDC102A | Q96A19 | 0 | 0 | 0 | 0 | 0 |
| CCDC115 | Q96NT0 | 0 | 0 | 0 | 0 | 0 |
| CCDC124 | Q96CT7 | 146944.67 | 0 | 89279.7 | 92177.16 | 0 |
| CCDC127 | Q96BQ5 | 0 | 0 | 0 | 0 | 0 |
| CCDC134 | Q9H6E4 | 0 | 0 | 0 | 0 | 0 |
| CCDC141 | Q6ZP82-2 | 0 | 0 | 0 | 45102.7 | 55378.555 |

| Gene | ID | s1_16 | s2_21 | s2_22 | s2_23 | s3_31 |
|---|---|---|---|---|---|---|
| CCDC167 | Q9P0B6 | 0 | 0 | 0 | 0 | 0 |
| CCDC22 | O60826 | 0 | 0 | 214212.28 | 0 | 119531.516 |
| CCDC25 | Q86WR0 | 0 | 0 | 0 | 0 | 0 |
| CCDC32 | Q9BV29-2 | 0 | 0 | 0 | 0 | 0 |
| CCDC43 | Q96MW1-2 | 0 | 0 | 0 | 0 | 0 |
| CCDC47 | Q96A33-2 | 0 | 0 | 0 | 243721.644 | 64809.96 |
| CCDC50 | Q8IVM0-2 | 0 | 0 | 0 | 0 | 0 |
| CCDC51 | Q96ER9-2 | 0 | 0 | 0 | 0 | 0 |
| CCDC6 | Q16204 | 160803.13 | 228411.69 | 114642.08 | 121262.39 | 84142.805 |
| CCDC8 | Q9H0W5 | 0 | 0 | 0 | 0 | 0 |
| CCDC80 | Q76M96-2 | 0 | 0 | 0 | 0 | 0 |
| CCDC82 | Q8N4S0 | 0 | 0 | 0 | 0 | 0 |
| CCDC88A | Q3V6T2-2 | 0 | 0 | 0 | 0 | 0 |
| CCDC9 | Q9Y3X0 | 0 | 0 | 0 | 0 | 0 |
| CCDC90B | Q9GZT6-2 | 0 | 0 | 0 | 0 | 0 |
| CCDC97 | Q96F63 | 189619.23 | 0 | 93832.26 | 129804.1 | 110283.6 |
| CCKAR | P32238 | 0 | 0 | 0 | 0 | 0 |
| CCM2 | Q9BSQ5-2 | 0 | 0 | 74268.87 | 0 | 0 |
| CCND2 | P30279 | 0 | 0 | 0 | 0 | 0 |
| CCNL1 | Q9UK58-4 | 0 | 0 | 0 | 0 | 0 |
| CCNL1 | Q9UK58-6 | 0 | 0 | 0 | 0 | 0 |
| CCNY | Q8ND76-2 | 0 | 0 | 117545.164 | 0 | 0 |
| CCNYL1 | Q8N7R7-2 | 0 | 0 | 0 | 0 | 0 |
| CCP110 | O43303-2 | 0 | 0 | 0 | 0 | 0 |
| CCS | O14618 | 0 | 0 | 140790.89 | 0 | 0 |
| CCT2 | P78371 | 2143777.46 | 420501.59 | 1414057.065 | 1450274.434 | 1257208.41 |
| CCT3 | P49368 | 1494157.193 | 753772.37 | 1525691.257 | 1261035.39 | 1011691.42 |
| CCT4 | P50991 | 1150533.91 | 478027.5 | 1343940.484 | 1123092.416 | 786125.19 |
| CCT5 | P48643 | 1615420.67 | 299154.5 | 1220332.108 | 1486452.545 | 1661644.818 |
| CCT6A | P40227 | 1559847.93 | 531745.5 | 972071.19 | 985591.784 | 920978.35 |
| CCT7 | Q99832 | 676496.626 | 405129.145 | 488006.94 | 671578.4 | 607200.92 |
| CCT8 | P50990 | 818095.8 | 552318.7 | 1231195.2 | 891412.2 | 568983.4 |
| CCT8 | P50990-2 | 96475.502 | 86901.63 | 81456.914 | 58699.996 | 56654.203 |
| CD109 | Q6YHK3 | 0 | 0 | 178856.42 | 338015.16 | 233109.81 |
| CD109 | Q6YHK3-2 | 0 | 0 | 23966.541 | 0 | 0 |
| CD14 | P08571 | 0 | 0 | 38772.59 | 103379.336 | 111493.92 |
| CD163 | Q86VB7-2 | 0 | 0 | 0 | 0 | 0 |
| CD200 | P41217-2 | 0 | 0 | 0 | 0 | 0 |
| CD244 | Q9BZW8-2 | 0 | 0 | 0 | 0 | 0 |
| CD248 | Q9HCU0 | 0 | 0 | 0 | 0 | 0 |
| CD276 | Q5ZPR3-4 | 440110.88 | 576202.1 | 684199.5 | 612158.9 | 440329.47 |
| CD276 | Q5ZPR3-3 | 0 | 34713.215 | 45773.816 | 37081.695 | 0 |
| CD2AP | Q9Y5K6 | 0 | 0 | 33270.625 | 0 | 77903.24 |

| Gene | ID | s1_16 | s2_21 | s2_22 | s2_23 | s3_31 |
| --- | --- | --- | --- | --- | --- | --- |
| CD2BP2 | O95400 | 421415.72 | 112363.93 | 164470.62 | 153772.69 | 81320.52 |
| CD34 | P28906 | 0 | 0 | 648769.44 | 778723.7 | 0 |
| CD34 | P28906-2 | 0 | 0 | 0 | 0 | 0 |
| CD36 | P16671 | 0 | 0 | 0 | 0 | 181885.08 |
| CD36 | P16671-3 | 0 | 0 | 0 | 0 | 0 |
| CD44 | P16070-17 | 0 | 302634.47 | 273164.8 | 163895.05 | 0 |
| CD44 | P16070-10 | 0 | 0 | 0 | 0 | 0 |
| CD47 | Q08722-4 | 0 | 0 | 0 | 0 | 0 |
| CD59 | P13987-2 | 0 | 0 | 0 | 0 | 0 |
| CD5L | O43866 | 0 | 0 | 0 | 0 | 0 |
| CD63 | P08962-2 | 0 | 0 | 0 | 0 | 0 |
| CD68 | P34810-2 | 0 | 0 | 0 | 0 | 0 |
| CD81 | P60033 | 337112.6 | 583628.86 | 1359144.01 | 764865.4 | 358102.445 |
| CD9 | P21926 | 0 | 0 | 129835.945 | 0 | 103652.69 |
| CD93 | Q9NPY3 | 0 | 0 | 0 | 0 | 0 |
| CD99 | P14209-3 | 0 | 213378.52 | 97222.46 | 0 | 0 |
| CD99L2 | Q8TCZ2-2 | 0 | 0 | 0 | 0 | 0 |
| CDA | P32320 | 0 | 0 | 0 | 0 | 0 |
| CDC16 | Q13042-2 | 0 | 0 | 0 | 0 | 0 |
| CDC23 | Q9UJX2-3 | 0 | 0 | 0 | 0 | 0 |
| CDC27 | P30260-2 | 0 | 0 | 0 | 0 | 0 |
| CDC37 | Q16543 | 1347021.187 | 173699.84 | 1313681.1 | 1109874 | 1518914.4 |
| CDC40 | O60508 | 38303.402 | 0 | 0 | 0 | 0 |
| CDC42 | P60953 | 626179.582 | 212699.78 | 593878.8 | 807056.06 | 763326.4 |
| CDC42BPB | Q9Y5S2 | 0 | 0 | 112384.27 | 91205.13 | 0 |
| CDC42EP1 | Q00587-2 | 0 | 0 | 0 | 0 | 0 |
| CDC42EP2 | O14613 | 0 | 0 | 0 | 0 | 0 |
| CDC42EP4 | Q9H3Q1 | 0 | 0 | 102158.5 | 0 | 0 |
| CDC42EP5 | Q6NZY7 | 0 | 0 | 0 | 0 | 0 |
| CDC5L | Q99459 | 573154.924 | 301020.164 | 294090.78 | 384696.308 | 252635.165 |
| CDC73 | Q6P1J9 | 192101.087 | 0 | 56244.492 | 0 | 0 |
| CDH1 | P12830-2 | 0 | 0 | 0 | 0 | 0 |
| CDH11 | P55287 | 165794.34 | 0 | 112703.18 | 202045.02 | 126193.15 |
| CDH11 | P55287-2 | 0 | 59938.473 | 42052.004 | 30670.318 | 34382.496 |
| CDH13 | P55290-4 | 0 | 0 | 139434.47 | 0 | 0 |
| CDH15 | P55291 | 0 | 0 | 0 | 0 | 0 |
| CDH2 | P19022-2 | 183226.6 | 27542.342 | 106495.27 | 196628.14 | 85425.516 |
| CDH5 | P33151-2 | 0 | 0 | 0 | 0 | 0 |
| CDIPT | O14735-3 | 0 | 0 | 42502.125 | 24948.904 | 0 |
| CDK1 | P06493 | 277020.6 | 413140.3 | 264743 | 0 | 0 |
| CDK11B | P21127-10 | 59884.145 | 0 | 0 | 0 | 0 |
| CDK13 | Q14004-2 | 16127.871 | 0 | 0 | 0 | 118003.89 |
| CDK2 | P24941-2 | 379002.7 | 217958.61 | 139660.36 | 0 | 0 |

| Gene | ID | s1_16 | s2_21 | s2_22 | s2_23 | s3_31 |
| --- | --- | --- | --- | --- | --- | --- |
| CDK2AP1 | O14519 | 0 | 0 | 0 | 0 | 0 |
| CDK2AP1 | O14519-2 | 0 | 0 | 0 | 0 | 0 |
| CDK5 | Q00535-2 | 0 | 0 | 0 | 0 | 0 |
| CDK5RAP2 | Q96SN8-2 | 0 | 0 | 0 | 0 | 0 |
| CDK5RAP3 | Q96JB5 | 0 | 0 | 0 | 0 | 0 |
| CDK5RAP3 | Q96JB5-2 | 0 | 0 | 0 | 0 | 0 |
| CDK6 | Q00534 | 0 | 387342.62 | 196927.92 | 132440.27 | 107774.78 |
| CDKN1C | P49918-2 | 0 | 0 | 170655.94 | 0 | 0 |
| CDKN2AIP | Q9NXV6 | 0 | 0 | 0 | 0 | 0 |
| CDKN2AIPNL | Q96HQ2 | 114282.15 | 0 | 0 | 0 | 0 |
| CDNF | Q49AH0-2 | 0 | 0 | 0 | 0 | 0 |
| CDON | Q4KMG0-2 | 0 | 0 | 0 | 0 | 0 |
| CDS2 | O95674 | 0 | 0 | 0 | 0 | 0 |
| CDSN | Q15517 | 0 | 0 | 0 | 0 | 0 |
| CDV3 | Q9UKY7-2 | 150828.36 | 0 | 156123.27 | 105825.51 | 0 |
| CDYL | Q9Y232-2 | 0 | 0 | 0 | 0 | 0 |
| CEACAM8 | P31997 | 0 | 0 | 0 | 0 | 0 |
| CEBPZ | Q03701 | 0 | 0 | 43945.4 | 0 | 0 |
| CEFIP | Q711Q0 | 0 | 0 | 0 | 0 | 0 |
| CELF1 | Q92879-4 | 412275.78 | 308596.84 | 219756.28 | 136036.17 | 125684.516 |
| CELF1 | Q92879-2 | 41224.363 | 0 | 0 | 0 | 0 |
| CELF2 | O95319-2 | 0 | 0 | 229483.22 | 331526.56 | 257315.78 |
| CEMIP2 | Q9UHN6-2 | 0 | 0 | 0 | 0 | 0 |
| CENPC | Q03188-2 | 0 | 0 | 0 | 0 | 0 |
| CENPC | Q03188 | 13627.556 | 0 | 0 | 0 | 0 |
| CENPP | Q6IPU0 | 0 | 0 | 0 | 0 | 0 |
| CENPV | Q7Z7K6 | 0 | 336623 | 637573.4 | 0 | 0 |
| CENPV | Q7Z7K6-3 | 0 | 0 | 0 | 0 | 0 |
| CEP135 | Q66GS9 | 0 | 0 | 0 | 0 | 0 |
| CEP170 | Q5SW79-2 | 0 | 0 | 391774.56 | 0 | 0 |
| CEP170 | Q5SW79-3 | 21483.271 | 30684.08 | 35050.332 | 70035.734 | 79780.164 |
| CEP192 | Q8TEP8-1 | 0 | 0 | 0 | 0 | 0 |
| CEP250 | Q9BV73 | 0 | 0 | 0 | 0 | 0 |
| CEP41 | Q9BYV8 | 0 | 0 | 0 | 0 | 0 |
| CEP43 | O95684-2 | 0 | 0 | 0 | 0 | 0 |
| CEP97 | Q8IW35-2 | 0 | 0 | 0 | 42545.277 | 0 |
| CEPT1 | Q9Y6K0 | 0 | 0 | 0 | 0 | 0 |
| CERS2 | Q96G23 | 0 | 54220.53 | 51874.598 | 42864.176 | 0 |
| CERS4 | Q9HA82 | 0 | 0 | 0 | 0 | 0 |
| CERS6 | Q6ZMG9-2 | 0 | 45582.945 | 51027.52 | 41424.79 | 40133.383 |
| CERT1 | Q9Y5P4-2 | 0 | 0 | 0 | 0 | 0 |
| CES1 | P23141-2 | 0 | 0 | 0 | 0 | 0 |
| CES2 | O00748-4 | 0 | 0 | 0 | 0 | 0 |

| Gene | ID | s1_16 | s2_21 | s2_22 | s2_23 | s3_31 |
|---|---|---|---|---|---|---|
| CES4A | Q5XG92-2 | 0 | 0 | 0 | 0 | 0 |
| CETN2 | P41208 | 449106.5 | 0 | 246451.02 | 0 | 0 |
| CFAP20 | Q9Y6A4 | 0 | 0 | 0 | 0 | 0 |
| CFAP298 | P57076 | 0 | 0 | 0 | 0 | 0 |
| CFAP36 | Q96G28-2 | 0 | 0 | 0 | 0 | 0 |
| CFB | P00751 | 0 | 0 | 0 | 321202.72 | 144063.94 |
| CFD | P00746 | 0 | 0 | 0 | 0 | 0 |
| CFDP1 | Q9UEE9 | 0 | 0 | 0 | 0 | 0 |
| CFH | P08603 | 0 | 0 | 103114.984 | 195245.77 | 130836.4 |
| CFHR1 | Q03591 | 0 | 0 | 0 | 0 | 0 |
| CFI | P05156 | 0 | 0 | 0 | 0 | 0 |
| CFL1 | P23528 | 12483441.87 | 2910560.51 | 11687460.75 | 12096251.97 | 7132755.99 |
| CFL2 | Q9Y281 | 4127935.31 | 2139359.8 | 4570839 | 6155224.15 | 4667793.695 |
| CFL2 | Q9Y281-3 | 64380.82 | 0 | 0 | 0 | 0 |
| CFP | P27918 | 0 | 0 | 0 | 0 | 0 |
| CGGBP1 | Q9UFW8 | 0 | 0 | 0 | 0 | 0 |
| CHAD | O15335 | 0 | 324067.7 | 262844.49 | 0 | 0 |
| CHADL | Q6NUI6-2 | 0 | 0 | 72155.056 | 35568.836 | 0 |
| CHAF1A | Q13111-3 | 0 | 0 | 0 | 0 | 0 |
| CHAF1A | Q13111 | 0 | 0 | 0 | 0 | 0 |
| CHAF1B | Q13112 | 0 | 0 | 0 | 0 | 0 |
| CHAMP1 | Q96JM3 | 107444.734 | 42431.117 | 199017.36 | 0 | 0 |
| CHCHD10 | Q8WYQ3 | 0 | 0 | 0 | 0 | 0 |
| CHCHD2 | Q9Y6H1 | 0 | 0 | 0 | 0 | 0 |
| CHCHD2P9 | Q5T1J5 | 0 | 0 | 0 | 0 | 0 |
| CHCHD3 | Q9NX63 | 115424.734 | 0 | 62784.68 | 80731.06 | 61969.363 |
| CHCHD6 | Q9BRQ6 | 0 | 0 | 0 | 0 | 0 |
| CHD3 | Q12873-2 | 395966.056 | 55116.27 | 210801.72 | 299665.635 | 202640.784 |
| CHD4 | Q14839-2 | 446792.08 | 408646.827 | 274304.016 | 302196.626 | 191995.387 |
| CHD8 | Q9HCK8-2 | 0 | 0 | 0 | 0 | 0 |
| CHDH | Q8NE62 | 0 | 0 | 0 | 0 | 0 |
| CHERP | Q8IWX8 | 66211.11 | 0 | 95292.375 | 0 | 0 |
| CHID1 | Q9BWS9-2 | 0 | 0 | 0 | 0 | 0 |
| CHIT1 | Q13231-2 | 0 | 0 | 0 | 0 | 0 |
| CHKB | Q9Y259 | 0 | 0 | 209483.48 | 0 | 0 |
| CHMP2A | O43633 | 0 | 0 | 0 | 0 | 0 |
| CHMP2B | Q9UQN3-2 | 0 | 0 | 0 | 0 | 0 |
| CHMP3 | Q9Y3E7-2 | 0 | 0 | 0 | 1177215.5 | 0 |
| CHMP4A | Q9BY43-2 | 0 | 0 | 308829.06 | 0 | 0 |
| CHMP4B | Q9H444 | 368244.3 | 184914.45 | 157134.62 | 174773.16 | 131517.28 |
| CHMP5 | Q9NZZ3 | 318664.72 | 46177.367 | 349874.4 | 224899.17 | 130315.05 |
| CHMP6 | Q96FZ7 | 0 | 0 | 0 | 0 | 0 |
| CHMP7 | Q8WUX9 | 0 | 0 | 68591.99 | 0 | 51242.51 |

| Gene | ID | s1_16 | s2_21 | s2_22 | s2_23 | s3_31 |
| --- | --- | --- | --- | --- | --- | --- |
| CHN1 | P15882-3 | 0 | 0 | 0 | 0 | 0 |
| CHORDC1 | Q9UHD1 | 0 | 0 | 109836.125 | 98026.945 | 78821.19 |
| CHP1 | Q99653 | 73202.664 | 0 | 111124.305 | 168089.964 | 163194.11 |
| CHRAC1 | Q9NRG0 | 0 | 0 | 0 | 0 | 0 |
| CHST14 | Q8NCH0 | 0 | 0 | 0 | 0 | 0 |
| CHST3 | Q7LGC8 | 0 | 0 | 0 | 0 | 0 |
| CHST9 | Q7L1S5 | 0 | 0 | 0 | 0 | 0 |
| CHSY1 | Q86X52 | 0 | 0 | 0 | 0 | 0 |
| CHTOP | Q9Y3Y2-3 | 122092.76 | 76472.1 | 137182.578 | 84726.55 | 81353.85 |
| CIAO1 | O76071 | 0 | 0 | 0 | 0 | 0 |
| CIAO2A | Q9H5X1 | 0 | 0 | 0 | 0 | 0 |
| CIAO2B | Q9Y3D0 | 0 | 0 | 0 | 0 | 0 |
| CIAO3 | Q9H6Q4-3 | 0 | 0 | 0 | 0 | 0 |
| CIAPIN1 | Q6FI81-3 | 305283.5 | 0 | 949170 | 195540.53 | 79860.01 |
| CIC | Q96RK0 | 0 | 0 | 0 | 0 | 0 |
| CILP | O75339 | 0 | 0 | 0 | 0 | 0 |
| CILP2 | Q8IUL8 | 0 | 0 | 0 | 117280.825 | 0 |
| CIRBP | Q14011 | 3775363.125 | 684725.9 | 1991616.8 | 1732055.9 | 1249321.6 |
| CIRBP | Q14011-2 | 0 | 0 | 0 | 0 | 0 |
| CISD1 | Q9NZ45 | 61084.67 | 0 | 0 | 0 | 0 |
| CISD2 | Q8N5K1 | 0 | 143463.11 | 202856.02 | 0 | 0 |
| CIZ1 | Q9ULV3-5 | 23667.725 | 0 | 0 | 0 | 0 |
| CKAP4 | Q07065 | 1388741.3 | 1564426.57 | 2015166.65 | 1399801.37 | 1117625.35 |
| CKAP5 | Q14008-2 | 74524.22 | 25877.03 | 119859.08 | 149374.74 | 68524.03 |
| CKB | P12277 | 27025974.9 | 25351310 | 42948320.55 | 83992649.8 | 63482615.05 |
| CKM | P06732 | 559919.473 | 4548359.702 | 6058954.22 | 16253938.67 | 13473915.85 |
| CKMT1A | P12532-2 | 0 | 0 | 0 | 0 | 0 |
| CKMT2 | P17540 | 0 | 0 | 205979.98 | 0 | 297863.56 |
| CLASP1 | Q7Z460 | 160222.94 | 0 | 185689.7 | 206808.53 | 169766.31 |
| CLASP1 | Q7Z460-5 | 0 | 0 | 32009.865 | 33218.434 | 0 |
| CLASP2 | O75122 | 0 | 0 | 89297.414 | 119473.45 | 0 |
| CLASP2 | O75122-3 | 0 | 0 | 150899.008 | 191410.607 | 0 |
| CLC | Q05315 | 0 | 0 | 0 | 0 | 0 |
| CLCC1 | Q96S66-2 | 0 | 0 | 0 | 0 | 0 |
| CLCN5 | P51795-2 | 0 | 0 | 25968.463 | 0 | 28545.865 |
| CLCN6 | P51797-5 | 0 | 0 | 0 | 0 | 0 |
| CLDND1 | Q9NY35-2 | 0 | 0 | 0 | 0 | 0 |
| CLEC3B | P05452 | 0 | 0 | 0 | 0 | 0 |
| CLGN | O14967 | 0 | 0 | 0 | 0 | 0 |
| CLIC1 | O00299 | 1502561.373 | 476293.34 | 2212548.8 | 1886298.73 | 1133262.46 |
| CLIC3 | O95833 | 0 | 0 | 0 | 0 | 0 |
| CLIC4 | Q9Y696 | 1045276.8 | 210270.97 | 461216.78 | 808744.94 | 664673.94 |
| CLIC5 | Q9NZA1-2 | 0 | 0 | 0 | 0 | 0 |

| Gene | ID | s1_16 | s2_21 | s2_22 | s2_23 | s3_31 |
|---|---|---|---|---|---|---|
| CLINT1 | Q14677-3 | 223483.6 | 80013.86 | 0 | 65153.406 | 0 |
| CLIP1 | P30622-1 | 0 | 0 | 35731.25 | 0 | 0 |
| CLIP2 | Q9UDT6-2 | 31407.21 | 0 | 74268.516 | 128924.36 | 85840.7 |
| CLMP | Q9H6B4 | 0 | 0 | 0 | 0 | 0 |
| CLN6 | Q9NWW5 | 0 | 0 | 0 | 0 | 0 |
| CLNS1A | P54105 | 286124.34 | 269815.03 | 320354.6 | 123498.03 | 83775.66 |
| CLPB | Q9H078-2 | 0 | 0 | 0 | 0 | 0 |
| CLPP | Q16740 | 62412.715 | 0 | 112823.836 | 0 | 0 |
| CLPTM1 | O96005-3 | 0 | 0 | 49593.957 | 0 | 0 |
| CLPTM1L | Q96KA5-2 | 0 | 43687.086 | 54672.473 | 43522.586 | 38132.883 |
| CLPX | O76031 | 0 | 0 | 0 | 0 | 0 |
| CLSTN1 | O94985-2 | 0 | 0 | 69311.7 | 130579.414 | 0 |
| CLTA | P09496-3 | 0 | 0 | 0 | 0 | 0 |
| CLTB | P09497-2 | 0 | 0 | 0 | 0 | 0 |
| CLTC | Q00610-2 | 977876.024 | 598095.64 | 1323454.19 | 1393902.234 | 1338279.16 |
| CLU | P10909-2 | 0 | 66510.44 | 379585.26 | 971904.79 | 340743.22 |
| CLUH | O75153 | 0 | 0 | 0 | 0 | 0 |
| CLYBL | Q8N0X4 | 0 | 0 | 0 | 0 | 0 |
| CMA1 | P23946 | 0 | 0 | 0 | 0 | 0 |
| CMAS | Q8NFW8 | 0 | 0 | 0 | 0 | 0 |
| CMBL | Q96DG6 | 0 | 298956.47 | 73620.414 | 0 | 0 |
| CMC1 | Q7Z7K0 | 0 | 0 | 0 | 0 | 0 |
| CMPK1 | P30085-3 | 454102.06 | 629667.7 | 393499.38 | 358996.25 | 335246.28 |
| CMSS1 | Q9BQ75-2 | 0 | 0 | 0 | 0 | 0 |
| CMTR1 | Q8N1G2 | 0 | 0 | 32427.648 | 0 | 0 |
| CMYA5 | Q8N3K9 | 0 | 0 | 0 | 0 | 0 |
| CNBP | P62633-2 | 747746.28 | 324716.4 | 447170.78 | 281358.47 | 105678.47 |
| CNBP | P62633-4 | 742065.78 | 262806.38 | 399231.22 | 290045.44 | 107567.92 |
| CNDP2 | Q96KP4 | 1234913.64 | 233703.98 | 1121124 | 1028458.1 | 987003.4 |
| CNDP2 | Q96KP4-2 | 0 | 0 | 0 | 0 | 0 |
| CNIH1 | O95406 | 0 | 27296.111 | 48636.914 | 24471.469 | 0 |
| CNIH4 | Q9P003 | 0 | 0 | 0 | 0 | 0 |
| CNMD | O75829-2 | 47943.586 | 529984.244 | 536110.623 | 265850.775 | 0 |
| CNN1 | P51911 | 0 | 0 | 0 | 0 | 0 |
| CNN1 | P51911-2 | 0 | 0 | 0 | 0 | 0 |
| CNN2 | Q99439 | 337324.07 | 1614285 | 1148599.353 | 245162.395 | 0 |
| CNN3 | Q15417 | 1397333.628 | 1182250.94 | 2338342.324 | 1183886.15 | 488846.72 |
| CNNM3 | Q8NE01-2 | 0 | 0 | 0 | 0 | 0 |
| CNOT1 | A5YKK6 | 0 | 0 | 110595.625 | 154817.75 | 94875.766 |
| CNOT1 | A5YKK6-2 | 0 | 62612.86 | 64132.5 | 51129.305 | 40751.46 |
| CNOT10 | Q9H9A5-2 | 0 | 0 | 0 | 0 | 0 |
| CNOT11 | Q9UKZ1 | 0 | 0 | 0 | 0 | 0 |
| CNOT2 | Q9NZN8-5 | 0 | 0 | 0 | 0 | 0 |

| Gene | ID | s1_16 | s2_21 | s2_22 | s2_23 | s3_31 |
|---|---|---|---|---|---|---|
| CNOT2 | Q9NZN8-4 | 0 | 0 | 0 | 0 | 0 |
| CNOT3 | O75175 | 44495.863 | 0 | 109907.555 | 0 | 0 |
| CNOT4 | O95628-10 | 0 | 0 | 0 | 0 | 0 |
| CNOT7 | Q9UIV1-2 | 0 | 0 | 0 | 0 | 0 |
| CNOT9 | Q92600-2 | 0 | 0 | 0 | 0 | 0 |
| CNP | P09543-2 | 0 | 191772.45 | 118988.97 | 222394.4 | 199507.88 |
| CNPY2 | Q9Y2B0 | 108076.69 | 413691.25 | 548053.3 | 183909.25 | 0 |
| CNPY3 | Q9BT09 | 101233.18 | 255795.4 | 189323.1 | 0 | 0 |
| CNPY4 | Q8N129 | 0 | 223058.8 | 302405.1 | 0 | 0 |
| CNRIP1 | Q96F85-2 | 0 | 0 | 273168.28 | 195506.77 | 0 |
| CNTFR | P26992 | 0 | 0 | 111080.173 | 0 | 31137.549 |
| CNTN1 | Q12860-2 | 0 | 0 | 109484.25 | 130652.88 | 87785.5 |
| CNTN2 | Q02246 | 0 | 333788.06 | 287084 | 0 | 0 |
| CNTNAP1 | P78357 | 0 | 0 | 0 | 0 | 0 |
| COA3 | Q9Y2R0 | 0 | 0 | 0 | 0 | 0 |
| COASY | Q13057-2 | 0 | 0 | 0 | 0 | 0 |
| COBL | O75128-2 | 0 | 0 | 0 | 213587.4 | 198124.465 |
| COG1 | Q8WTW3 | 0 | 0 | 0 | 0 | 0 |
| COG2 | Q14746-2 | 0 | 0 | 0 | 0 | 0 |
| COG3 | Q96JB2-2 | 0 | 0 | 0 | 0 | 0 |
| COG3 | Q96JB2 | 0 | 0 | 0 | 0 | 0 |
| COG4 | Q9H9E3 | 0 | 0 | 0 | 0 | 0 |
| COG5 | Q9UP83-2 | 0 | 0 | 0 | 0 | 0 |
| COG6 | Q9Y2V7-2 | 0 | 0 | 0 | 0 | 0 |
| COG8 | Q96MW5 | 0 | 0 | 0 | 0 | 0 |
| COIL | P38432 | 0 | 0 | 0 | 0 | 0 |
| COL11A1 | P12107-2 | 175702.44 | 556321.4 | 215479.25 | 281458.06 | 128373.086 |
| COL11A1 | P12107-3 | 200921.517 | 354281.94 | 316000.37 | 174961.17 | 245899.81 |
| COL11A2 | P13942-2 | 675630.77 | 2655568.8 | 1971547.2 | 685431.7 | 0 |
| COL11A2 | P13942-8 | 67074.43 | 232039.45 | 213652.98 | 133289.86 | 0 |
| COL12A1 | Q99715 | 522286.684 | 1389032.29 | 1592745.48 | 2180301.66 | 1699616.1 |
| COL14A1 | Q05707-2 | 72109.74 | 278349.78 | 453532.53 | 547735.75 | 484442.66 |
| COL14A1 | Q05707 | 0 | 335460.498 | 324690.823 | 663919.76 | 618397.21 |
| COL15A1 | P39059 | 221680.59 | 337209.404 | 405209.17 | 327203.947 | 127948.47 |
| COL16A1 | Q07092-2 | 0 | 0 | 0 | 0 | 0 |
| COL16A1 | Q07092 | 0 | 0 | 0 | 0 | 0 |
| COL18A1 | P39060-1 | 139873.86 | 112452.9 | 216770.495 | 392350.173 | 291049.22 |
| COL19A1 | Q14993 | 0 | 0 | 0 | 0 | 0 |
| COL1A1 | P02452 | 2266295.03 | 2976972.1 | 3341996.5 | 1237680.82 | 1478505.47 |
| COL1A2 | P08123 | 1422504.04 | 4933122.7 | 4569686.3 | 2855602.34 | 2582048.5 |
| COL21A1 | Q96P44-3 | 0 | 163091.475 | 105713.625 | 301965.64 | 406966.97 |
| COL22A1 | Q8NFW1-2 | 0 | 0 | 0 | 0 | 18609.484 |
| COL26A1 | Q96A83-2 | 54258.144 | 104054.228 | 59013.53 | 75252.219 | 0 |

| Gene | ID | s1_16 | s2_21 | s2_22 | s2_23 | s3_31 |
|---|---|---|---|---|---|---|
| COL27A1 | Q8IZC6 | 0 | 0 | 0 | 0 | 0 |
| COL2A1 | P02458 | 1880292.99 | 2043081.54 | 2321791.59 | 409528.409 | 113239.374 |
| COL3A1 | P02461 | 416022.7 | 2124849.37 | 1792375.903 | 530801.905 | 386620.994 |
| COL4A1 | P02462 | 45563.133 | 224153.745 | 187273.01 | 203725.996 | 207360.62 |
| COL4A2 | P08572 | 17060.395 | 60643.816 | 248081.107 | 170141.405 | 294765.47 |
| COL4A6 | Q14031-2 | 0 | 0 | 0 | 0 | 0 |
| COL5A1 | P20908 | 534724.09 | 1337533.58 | 758498.96 | 1204819.18 | 723948.395 |
| COL5A2 | P05997 | 120030.266 | 677936.34 | 740296.72 | 530732.15 | 356730.36 |
| COL5A3 | P25940 | 0 | 0 | 108685.757 | 0 | 266594.2 |
| COL6A1 | P12109 | 583235.57 | 1119420.6 | 974887.98 | 1238585.48 | 1224739.26 |
| COL6A2 | P12110 | 390488.232 | 1371931.83 | 1077671.99 | 1261518.76 | 1103835.21 |
| COL6A2 | P12110-2 | 140728.73 | 569041.6 | 606575.2 | 736225.1 | 685385.94 |
| COL6A3 | P12111-2 | 271425.12 | 187124.8 | 287748.88 | 407133.25 | 294767.94 |
| COL6A3 | P12111 | 244568.8 | 1020586.2 | 1003067.43 | 1165963.47 | 1181362.7 |
| COL6A6 | A6NMZ7 | 0 | 198783.146 | 410944.916 | 1166503.43 | 1288343.6 |
| COL7A1 | Q02388-2 | 0 | 0 | 0 | 0 | 43199.43 |
| COL8A2 | P25067 | 0 | 0 | 0 | 0 | 0 |
| COL9A1 | P20849 | 560617.42 | 2032332.47 | 1868607.73 | 1445735.82 | 0 |
| COL9A2 | Q14055 | 273559.74 | 1905994.73 | 1687935.23 | 1247342.23 | 0 |
| COL9A3 | Q14050 | 95055.98 | 1669002.78 | 1914900.77 | 893961.56 | 0 |
| COLEC12 | Q5KU26 | 0 | 248937.83 | 174223.2 | 0 | 0 |
| COLGALT1 | Q8NBJ5 | 0 | 167484.95 | 185245.88 | 193081.5 | 130801.74 |
| COLGALT2 | Q8IYK4 | 0 | 0 | 0 | 0 | 0 |
| COMMD1 | Q8N668 | 0 | 0 | 64511.266 | 122749.586 | 0 |
| COMMD10 | Q9Y6G5 | 0 | 0 | 0 | 0 | 0 |
| COMMD2 | Q86X83-2 | 188202.06 | 0 | 88599.92 | 0 | 134908.11 |
| COMMD3 | Q9UBI1 | 235776.7 | 0 | 235889.94 | 206311.33 | 0 |
| COMMD4 | Q9H0A8 | 0 | 0 | 0 | 0 | 94224.45 |
| COMMD6 | Q7Z4G1-2 | 0 | 0 | 0 | 0 | 0 |
| COMMD7 | Q86VX2-2 | 0 | 0 | 52397.508 | 109371.27 | 92394.945 |
| COMMD8 | Q9NX08 | 0 | 0 | 0 | 0 | 0 |
| COMMD9 | Q9P000 | 197032.2 | 0 | 91055.4 | 108198.945 | 118032.72 |
| COMP | P49747 | 0 | 354449.41 | 356439.87 | 644589.786 | 123506.29 |
| COMP | P49747-2 | 0 | 0 | 27690.88 | 32222.09 | 0 |
| COMT | P21964-2 | 141564.98 | 66380.836 | 353071.83 | 414859.166 | 259282.13 |
| COPA | P53621-2 | 604135.284 | 464656.45 | 789459.377 | 863445.834 | 681787.56 |
| COPB1 | P53618 | 1950460.177 | 481284.63 | 722803.51 | 692701.05 | 695513.16 |
| COPB2 | P35606 | 1047317.93 | 688436.95 | 1162150.934 | 1241506.89 | 746065.23 |
| COPB2 | P35606-2 | 58071.832 | 32273.66 | 29452.697 | 0 | 0 |
| COPE | O14579 | 546895.207 | 406260.13 | 511198.16 | 375636.333 | 123430.9 |
| COPE | O14579-2 | 0 | 0 | 0 | 0 | 0 |
| COPG1 | Q9Y678 | 501014.75 | 540390.622 | 573416.745 | 741411.649 | 468361.74 |
| COPG2 | Q9UBF2 | 545648.3 | 254296.28 | 493698.38 | 500652.75 | 448780.6 |

| Gene | ID | s1_16 | s2_21 | s2_22 | s2_23 | s3_31 |
| --- | --- | --- | --- | --- | --- | --- |
| COPG2 | Q9UBF2-2 | 0 | 0 | 0 | 29019.469 | 0 |
| COPS2 | P61201-2 | 0 | 96522.98 | 152592.73 | 0 | 0 |
| COPS3 | Q9UNS2 | 427130.8 | 124602.61 | 288696.51 | 382753.693 | 249759.95 |
| COPS4 | Q9BT78 | 531401.914 | 337283.88 | 376776.28 | 425136.75 | 219570.17 |
| COPS4 | Q9BT78-2 | 0 | 0 | 0 | 0 | 0 |
| COPS5 | Q92905 | 216826.154 | 95999.336 | 176804.66 | 127315.14 | 136957.83 |
| COPS6 | Q7L5N1 | 128122.414 | 0 | 108120.19 | 136088.97 | 130151.61 |
| COPS7A | Q9UBW8 | 85693.625 | 0 | 77144.34 | 133602.16 | 143271.53 |
| COPS7B | Q9H9Q2 | 133663.31 | 0 | 59522.297 | 0 | 0 |
| COPS8 | Q99627 | 378554.53 | 0 | 429161.5 | 267324.88 | 150819.47 |
| COPZ1 | P61923 | 435584.1 | 119879.65 | 347450.44 | 263313.34 | 184858.52 |
| COPZ1 | P61923-4 | 0 | 0 | 0 | 0 | 0 |
| COPZ2 | Q9P299 | 0 | 0 | 0 | 0 | 0 |
| COQ10A | Q96MF6-2 | 0 | 0 | 0 | 0 | 0 |
| COQ3 | Q9NZJ6 | 0 | 0 | 0 | 0 | 0 |
| COQ5 | Q5HYK3 | 0 | 0 | 57102.402 | 0 | 77096.26 |
| COQ6 | Q9Y2Z9-3 | 0 | 0 | 0 | 0 | 0 |
| COQ7 | Q99807-2 | 0 | 0 | 0 | 0 | 0 |
| COQ8A | Q8NI60 | 0 | 0 | 0 | 0 | 0 |
| COQ9 | O75208 | 0 | 0 | 107854.25 | 0 | 77526.75 |
| CORO1A | P31146 | 159307.3 | 118381.2 | 98069.766 | 0 | 0 |
| CORO1B | Q9BR76 | 323219.086 | 343107.97 | 298024.56 | 224057.62 | 172142.17 |
| CORO1C | Q9ULV4-2 | 760092.71 | 196138.31 | 699996.3 | 1162777.14 | 1073467.01 |
| CORO6 | Q6QEF8-3 | 0 | 0 | 0 | 0 | 0 |
| CORO6 | Q6QEF8-5 | 0 | 0 | 0 | 0 | 0 |
| CORO7 | P57737-3 | 0 | 0 | 132039.698 | 274509.06 | 319467.06 |
| COTL1 | Q14019 | 616893.8 | 276744.9 | 613159.3 | 557880 | 434355.03 |
| COX11 | Q9Y6N1 | 0 | 0 | 0 | 0 | 0 |
| COX11 | Q9Y6N1-2 | 0 | 0 | 0 | 0 | 0 |
| COX17 | Q14061 | 0 | 0 | 0 | 0 | 0 |
| COX20 | Q5RI15-2 | 0 | 0 | 0 | 0 | 0 |
| COX4I1 | P13073 | 152646.27 | 0 | 161434.75 | 0 | 0 |
| COX5A | P20674 | 444093.44 | 256607.73 | 351442.01 | 143779.06 | 141914.22 |
| COX5B | P10606 | 47323.24 | 0 | 0 | 0 | 236069.11 |
| COX6A1 | P12074 | 0 | 0 | 0 | 0 | 0 |
| COX6A2 | Q02221 | 0 | 0 | 0 | 0 | 0 |
| COX6B1 | P14854 | 137711.52 | 0 | 25674.926 | 0 | 69007.96 |
| COX6C | P09669 | 50627.88 | 0 | 0 | 0 | 0 |
| COX7A1 | P24310 | 0 | 0 | 0 | 0 | 0 |
| COX7A2 | P14406 | 525665.56 | 0 | 0 | 0 | 0 |
| COX7A2L | O14548 | 0 | 0 | 0 | 0 | 75194.27 |
| COX7C | P15954 | 0 | 0 | 0 | 0 | 0 |
| CP | P00450 | 0 | 0 | 0 | 0 | 0 |

| Gene | ID | s1_16 | s2_21 | s2_22 | s2_23 | s3_31 |
|---|---|---|---|---|---|---|
| CPA3 | P15088 | 0 | 0 | 0 | 0 | 0 |
| CPE | P16870-2 | 0 | 0 | 0 | 0 | 0 |
| CPEB3 | Q8NE35-2 | 0 | 0 | 0 | 0 | 0 |
| CPM | P14384 | 0 | 0 | 0 | 0 | 0 |
| CPN1 | P15169 | 0 | 0 | 0 | 0 | 0 |
| CPN2 | P22792 | 0 | 0 | 0 | 0 | 0 |
| CPNE1 | Q99829 | 379177.97 | 647200.25 | 345596.47 | 348674.22 | 297381.28 |
| CPNE2 | Q96FN4 | 212119.97 | 568997 | 174491.86 | 166106.58 | 94578.43 |
| CPNE2 | Q96FN4-2 | 0 | 0 | 0 | 0 | 0 |
| CPNE3 | O75131 | 181741.73 | 236414.56 | 293778.06 | 228055.55 | 199947.42 |
| CPNE8 | Q86YQ8 | 0 | 387057.47 | 0 | 155720.81 | 0 |
| CPOX | P36551 | 0 | 0 | 115533.59 | 136600.83 | 0 |
| CPPED1 | Q9BRF8 | 0 | 0 | 116025.16 | 199204.28 | 104489.664 |
| CPQ | Q9Y646 | 0 | 152321.53 | 161014.6 | 0 | 0 |
| CPSF1 | Q10570 | 28699.312 | 0 | 62966.28 | 0 | 0 |
| CPSF2 | Q9P2I0 | 0 | 0 | 0 | 38165.52 | 0 |
| CPSF3 | Q9UKF6 | 0 | 0 | 0 | 0 | 0 |
| CPSF4 | O95639-2 | 38285.133 | 0 | 0 | 0 | 0 |
| CPSF6 | Q16630-2 | 244928.175 | 383832.98 | 267798.6 | 208009.32 | 148479.59 |
| CPSF7 | Q8N684-2 | 176290.38 | 225042.924 | 118725.54 | 0 | 63032.664 |
| CPT1A | P50416-2 | 0 | 0 | 0 | 0 | 0 |
| CPT1B | Q92523 | 0 | 0 | 0 | 0 | 0 |
| CPT2 | P23786 | 0 | 0 | 110624.04 | 64075.035 | 0 |
| CPXM1 | Q96SM3 | 0 | 0 | 80740.42 | 157021.17 | 99773.96 |
| CPXM2 | Q8N436 | 0 | 0 | 0 | 0 | 0 |
| CRABP1 | P29762 | 3720905.48 | 2048482.9 | 7581536.5 | 2470305.74 | 1102450.1 |
| CRABP2 | P29373 | 922249.608 | 544155.9 | 511469.2 | 480610.9 | 341880.66 |
| CRACD | Q6ZU35 | 0 | 0 | 0 | 0 | 0 |
| CRADD | P78560 | 0 | 0 | 0 | 0 | 0 |
| CRAT | P43155-2 | 99361.52 | 0 | 131579.9 | 98186.61 | 0 |
| CRAT | P43155-3 | 0 | 0 | 0 | 0 | 0 |
| CRBN | Q96SW2-2 | 0 | 0 | 0 | 0 | 0 |
| CREB1 | P16220 | 300777.38 | 0 | 127117.125 | 0 | 0 |
| CREB1 | P16220-2 | 0 | 0 | 0 | 0 | 0 |
| CREB5 | Q02930-2 | 0 | 0 | 0 | 0 | 0 |
| CREBBP | Q92793 | 51616.375 | 0 | 0 | 0 | 0 |
| CREBBP | Q92793-2 | 0 | 0 | 0 | 0 | 0 |
| CREG1 | O75629 | 0 | 0 | 0 | 0 | 0 |
| CRELD1 | Q96HD1-2 | 0 | 0 | 0 | 0 | 0 |
| CRELD1 | Q96HD1 | 0 | 0 | 0 | 0 | 0 |
| CRELD2 | Q6UXH1-4 | 0 | 0 | 0 | 0 | 0 |
| CRIP1 | P50238 | 0 | 0 | 0 | 0 | 0 |
| CRIP2 | P52943-2 | 489672.974 | 269482.84 | 521464.53 | 612338.7 | 0 |

| Gene | ID | s1_16 | s2_21 | s2_22 | s2_23 | s3_31 |
| --- | --- | --- | --- | --- | --- | --- |
| CRK | P46108 | 548506.94 | 147385 | 340316.2 | 320211.16 | 195564.12 |
| CRKL | P46109 | 1174305.806 | 234993.34 | 649001.4 | 558645.25 | 344688.34 |
| CRMP1 | Q14194-2 | 750634.36 | 2689710.5 | 976558.9 | 457995.62 | 166145.25 |
| CRNKL1 | Q9BZJ0-2 | 83507.59 | 0 | 68077.086 | 0 | 0 |
| CRNN | Q9UBG3 | 0 | 0 | 0 | 0 | 0 |
| CROCC | Q5TZA2 | 44068.04 | 0 | 0 | 55607.03 | 60425.223 |
| CROCC | Q5TZA2-2 | 0 | 0 | 0 | 0 | 0 |
| CRTAP | O75718 | 114315.47 | 424976.43 | 434293.44 | 303610.94 | 62840.582 |
| CRTC3 | Q6UUV7-3 | 36331.426 | 0 | 0 | 0 | 0 |
| CRYAB | P02511 | 23311.291 | 505303.23 | 1216945.41 | 2915397.24 | 3154502.33 |
| CRYBG1 | Q9Y4K1 | 0 | 0 | 0 | 0 | 0 |
| CRYBG3 | Q68DQ2 | 0 | 0 | 0 | 0 | 0 |
| CRYL1 | Q9Y2S2 | 179336.7 | 0 | 193805.61 | 240522.22 | 185953.36 |
| CRYM | Q14894 | 0 | 0 | 0 | 0 | 0 |
| CRYZ | Q08257 | 938068.75 | 460793.84 | 570324.25 | 489042.4 | 308852.7 |
| CRYZ | Q08257-3 | 33129.24 | 0 | 0 | 0 | 0 |
| CRYZL1 | O95825 | 156687.95 | 0 | 87322.89 | 94909.805 | 0 |
| CS | O75390 | 329849.16 | 669055.94 | 426156.34 | 435509.308 | 283066.06 |
| CSDE1 | O75534-4 | 1337634.9 | 780933.7 | 704565.2 | 1010202.4 | 642430.25 |
| CSDE1 | O75534-2 | 52378.594 | 0 | 0 | 44262.906 | 52330.613 |
| CSE1L | P55060-3 | 612744.6 | 275387.244 | 515518.133 | 499107.6 | 522125.402 |
| CSGALNACT2 | Q8N6G5-2 | 0 | 0 | 0 | 0 | 0 |
| CSK | P41240 | 118774.24 | 0 | 89143.08 | 102783.7 | 74973.51 |
| CSN1S1 | P02662 | 168924.433 | 0 | 0 | 0 | 0 |
| CSN1S2 | P02663 | 0 | 0 | 0 | 0 | 0 |
| CSN2 | P02666 | 0 | 0 | 0 | 0 | 163018.81 |
| CSN3 | P02668 | 0 | 0 | 0 | 0 | 0 |
| CSNK1A1 | P48729-3 | 175276.34 | 0 | 202082.05 | 0 | 0 |
| CSNK1D | P48730-2 | 0 | 0 | 0 | 0 | 0 |
| CSNK2A1 | P68400 | 864772.053 | 387430.2 | 480455.3 | 416033.97 | 303329.1 |
| CSNK2A2 | P19784 | 194129.66 | 114510.79 | 137193.36 | 163107.52 | 161350.86 |
| CSNK2B | P67870 | 335552.16 | 314847.97 | 189519.16 | 184773.77 | 115662.42 |
| CSPG4 | Q6UVK1 | 300981.84 | 546099 | 863450.6 | 662513.837 | 372958.237 |
| CSRP1 | P21291 | 146410.16 | 394343.94 | 318697.5 | 152394.66 | 0 |
| CSRP2 | Q16527 | 116158.94 | 353304.62 | 262693.28 | 0 | 0 |
| CSRP3 | P50461 | 0 | 0 | 266361.84 | 338187.34 | 126360.39 |
| CST3 | P01034 | 0 | 0 | 0 | 0 | 0 |
| CST6 | Q15828 | 0 | 0 | 0 | 0 | 0 |
| CSTB | P04080 | 348686.49 | 672396.7 | 554102.44 | 180351.45 | 0 |
| CSTF1 | Q05048 | 88975.957 | 70987 | 77132.63 | 128574.648 | 52460.24 |
| CSTF2 | P33240-2 | 75029.45 | 185978.782 | 100935.52 | 136135.85 | 0 |
| CSTF2T | Q9H0L4 | 55092.637 | 195564.82 | 110258.61 | 149194.777 | 64392.46 |
| CSTF3 | Q12996 | 0 | 0 | 140369.89 | 163763.914 | 55116.43 |

| Gene | ID | s1_16 | s2_21 | s2_22 | s2_23 | s3_31 |
|---|---|---|---|---|---|---|
| CTBP1 | Q13363-2 | 412702.99 | 660568.064 | 293809.69 | 318037.93 | 213516.81 |
| CTBP2 | P56545-2 | 668449.345 | 537908.74 | 284508.246 | 221723.3 | 87653.83 |
| CTCF | P49711 | 0 | 0 | 122864.67 | 98971.41 | 0 |
| CTDNEP1 | O95476 | 0 | 0 | 0 | 0 | 0 |
| CTDP1 | Q9Y5B0-4 | 0 | 0 | 0 | 0 | 0 |
| CTDSP1 | Q9GZU7-2 | 0 | 0 | 0 | 0 | 0 |
| CTDSPL | O15194-2 | 0 | 0 | 0 | 0 | 0 |
| CTDSPL2 | Q05D32-2 | 0 | 0 | 0 | 0 | 0 |
| CTHRC1 | Q96CG8 | 0 | 273038.05 | 253172.92 | 160066.97 | 0 |
| CTIF | O43310-2 | 0 | 0 | 0 | 0 | 0 |
| CTNNA1 | P35221 | 357863.77 | 433212.59 | 424016.9 | 444790.14 | 317683.764 |
| CTNNA1 | P35221-2 | 0 | 0 | 0 | 25613.875 | 35535.7 |
| CTNNA2 | P26232-2 | 638417.886 | 240008.32 | 595246.26 | 759007.604 | 676250.73 |
| CTNNB1 | P35222 | 369340.83 | 319105.128 | 369767.063 | 321599.396 | 292679.237 |
| CTNNBL1 | Q8WYA6-4 | 0 | 0 | 90388.266 | 0 | 0 |
| CTNND1 | O60716-2 | 209108.895 | 347568.46 | 373409.51 | 251245.97 | 305254.565 |
| CTNND1 | O60716-10 | 0 | 0 | 0 | 0 | 31913.457 |
| CTPS1 | P17812 | 193073.62 | 131881.08 | 95000.06 | 147852.08 | 109363.516 |
| CTPS2 | Q9NRF8 | 247319.06 | 89984.31 | 127196.83 | 170288.55 | 57627.055 |
| CTR9 | Q6PD62 | 26323.314 | 0 | 130204.13 | 111245.98 | 0 |
| CTSA | P10619-2 | 0 | 0 | 0 | 0 | 0 |
| CTSB | P07858 | 306448.97 | 0 | 416556.38 | 448274.25 | 0 |
| CTSC | P53634 | 183959.25 | 223557.06 | 125428.76 | 216963.58 | 134238.62 |
| CTSD | P07339 | 1820795.96 | 262355.06 | 1429785.5 | 1101351.873 | 882682.06 |
| CTSG | P08311 | 0 | 0 | 0 | 0 | 0 |
| CTSH | P09668 | 0 | 0 | 0 | 0 | 0 |
| CTSK | P43235 | 0 | 0 | 0 | 0 | 0 |
| CTSL | P07711 | 0 | 0 | 0 | 0 | 0 |
| CTSS | P25774-2 | 0 | 0 | 0 | 0 | 0 |
| CTSV | O60911 | 0 | 0 | 0 | 0 | 0 |
| CTSZ | Q9UBR2 | 692618.2 | 169254.8 | 700278.9 | 875829.56 | 534297.6 |
| CTTN | Q14247 | 349166.17 | 722558.05 | 647666.56 | 147186.14 | 0 |
| CUL1 | Q13616 | 224841.61 | 0 | 187091.67 | 232374.92 | 154045.12 |
| CUL2 | Q13617-2 | 96118.77 | 0 | 93686.85 | 158472.7 | 146346.47 |
| CUL3 | Q13618-2 | 218594.44 | 227270.73 | 113869.17 | 150419.3 | 132971.17 |
| CUL4A | Q13619 | 79533.76 | 84050.85 | 66366.14 | 62516.887 | 0 |
| CUL4A | Q13619-2 | 0 | 0 | 0 | 0 | 0 |
| CUL4B | Q13620-1 | 0 | 57273.496 | 159783.08 | 0 | 0 |
| CUL5 | Q93034 | 0 | 0 | 118109.39 | 0 | 88971.836 |
| CUL7 | Q14999-2 | 0 | 25291.707 | 108620.828 | 30056.34 | 72328.38 |
| CUSTOS | Q96C57 | 0 | 0 | 0 | 0 | 0 |
| CUTA | O60888-2 | 846242.44 | 0 | 191660.3 | 255578.1 | 322167.88 |
| CUTC | Q9NTM9 | 0 | 0 | 0 | 0 | 0 |

| Gene | ID | s1_16 | s2_21 | s2_22 | s2_23 | s3_31 |
| --- | --- | --- | --- | --- | --- | --- |
| CUX1 | P39880-2 | 79747.11 | 0 | 50484.88 | 0 | 0 |
| CUX1 | Q13948-10 | 0 | 0 | 29006.799 | 21737.635 | 0 |
| CUX2 | O14529 | 0 | 0 | 0 | 0 | 0 |
| CWC15 | Q9P013 | 112023.58 | 0 | 143233.44 | 0 | 0 |
| CWC27 | Q6UX04 | 252432.97 | 0 | 105283.125 | 120045.36 | 95861.63 |
| CWF19L1 | Q69YN2 | 0 | 0 | 0 | 0 | 0 |
| CXorf56 | Q9H5V9-2 | 0 | 0 | 0 | 0 | 0 |
| CXXC1 | Q9P0U4-2 | 0 | 0 | 0 | 0 | 0 |
| CYB5A | P00167 | 0 | 0 | 162284.25 | 0 | 0 |
| CYB5B | O43169 | 298180.44 | 0 | 287285.57 | 291645.12 | 213716.56 |
| CYB5R1 | Q9UHQ9 | 0 | 173270.22 | 309855.17 | 325428.876 | 233304.785 |
| CYB5R2 | Q6BCY4 | 263547.28 | 0 | 88517.734 | 174829.92 | 106515.09 |
| CYB5R2 | Q6BCY4-2 | 0 | 0 | 0 | 49408.56 | 55355.52 |
| CYB5R3 | P00387-2 | 268232.62 | 607256.77 | 457528.45 | 522704.804 | 439930.474 |
| CYBB | P04839 | 0 | 0 | 0 | 0 | 0 |
| CYBC1 | Q9BQA9-2 | 0 | 0 | 0 | 0 | 0 |
| CYC1 | P08574 | 89901.453 | 68445.58 | 198248.572 | 135057.226 | 244718.274 |
| CYCS | P99999 | 96047.234 | 550449.75 | 311053.44 | 125083.15 | 0 |
| CYFIP1 | Q7L576 | 0 | 94848.746 | 126167.24 | 153507.113 | 96816.49 |
| CYGB | Q8WWM9 | 0 | 0 | 0 | 0 | 0 |
| CYP20A1 | Q6UW02-2 | 0 | 30289.19 | 36122.973 | 23467.111 | 0 |
| CYP2G1P | Q6ZSU1 | 0 | 0 | 0 | 0 | 0 |
| CYP51A1 | Q16850-2 | 0 | 0 | 0 | 0 | 0 |
| CYP7B1 | O75881 | 0 | 0 | 0 | 0 | 0 |
| CYRIB | Q9NUQ9 | 261763.95 | 204752.34 | 301376.06 | 141831.94 | 150103.7 |
| CYTH2 | Q99418-2 | 0 | 0 | 0 | 0 | 0 |
| CYTL1 | Q9NRR1 | 0 | 0 | 0 | 0 | 0 |
| CZIB | Q9NWV4 | 641649.45 | 342935.78 | 429153.22 | 275010.5 | 97712.31 |
| D2HGDH | Q8N465-2 | 0 | 0 | 0 | 0 | 0 |
| DAB2 | P98082 | 0 | 49072.63 | 231002.98 | 207657.75 | 172373.33 |
| DAB2 | P98082-3 | 52994.19 | 72264.37 | 68849.28 | 91855.4 | 77337.87 |
| DACH1 | Q9UI36-2 | 0 | 0 | 0 | 0 | 0 |
| DAD1 | P61803 | 0 | 0 | 0 | 0 | 0 |
| DAG1 | Q14118 | 0 | 0 | 120748.914 | 0 | 84205.14 |
| DAP3 | P51398-2 | 0 | 0 | 0 | 0 | 0 |
| DAPK2 | Q9UIK4-2 | 0 | 0 | 0 | 0 | 0 |
| DARS1 | P14868 | 675870.788 | 509428.41 | 605791.21 | 388428.25 | 286491.38 |
| DARS1 | P14868-2 | 0 | 0 | 0 | 0 | 0 |
| DARS2 | Q6PI48 | 0 | 0 | 79709.52 | 110335.71 | 0 |
| DAXX | Q9UER7-2 | 0 | 0 | 116322.11 | 0 | 0 |
| DAXX | Q9UER7 | 0 | 0 | 0 | 0 | 0 |
| DAZAP1 | Q96EP5-2 | 413959.736 | 147046.216 | 359992.84 | 262311.997 | 222544.77 |
| DBI | P07108-2 | 112614.8 | 0 | 0 | 0 | 0 |

| Gene | ID | s1_16 | s2_21 | s2_22 | s2_23 | s3_31 |
|---|---|---|---|---|---|---|
| DBN1 | Q16643 | 2933833 | 1377546.8 | 2469632.2 | 2171035 | 2084555.5 |
| DBN1 | Q16643-3 | 417069.63 | 126988.914 | 94346.42 | 149611.14 | 92113.87 |
| DBNL | Q9UJU6-2 | 369509.66 | 276206.3 | 475457.1 | 281392.34 | 144608.14 |
| DBNL | Q9UJU6 | 0 | 0 | 0 | 0 | 0 |
| DBR1 | Q9UK59 | 0 | 0 | 166764.53 | 0 | 0 |
| DBT | P11182 | 100507.82 | 0 | 120634.17 | 126698.88 | 89604.2 |
| DCAF11 | Q8TEB1 | 0 | 0 | 0 | 0 | 0 |
| DCAF6 | Q58WW2-2 | 0 | 0 | 0 | 0 | 0 |
| DCAF7 | P61962 | 729518.26 | 626744.82 | 827470.8 | 221863.36 | 143244.72 |
| DCAF8 | Q5TAQ9 | 0 | 0 | 0 | 0 | 0 |
| DCAKD | Q8WVC6 | 0 | 0 | 0 | 0 | 0 |
| DCAKD | Q8WVC6-2 | 0 | 0 | 0 | 0 | 0 |
| DCD | P81605 | 0 | 0 | 0 | 0 | 0 |
| DCDC2B | A2VCK2 | 248980.52 | 0 | 0 | 0 | 0 |
| DCHS1 | Q96JQ0 | 0 | 224245.52 | 390757.06 | 588829.8 | 525650.5 |
| DCK | P27707 | 0 | 0 | 0 | 0 | 0 |
| DCLK1 | O15075-2 | 0 | 0 | 102117.54 | 351225.38 | 289175.14 |
| DCN | P07585 | 140133.47 | 2183112.784 | 749455.13 | 1151271.6 | 1725679.316 |
| DCP1A | Q9NPI6-2 | 0 | 0 | 0 | 0 | 0 |
| DCP1A | Q9NPI6 | 39537.598 | 55318.047 | 45732.95 | 40370.453 | 50204.656 |
| DCP1B | Q8IZD4 | 0 | 0 | 0 | 41302.92 | 48884.137 |
| DCPS | Q96C86 | 416515.1 | 0 | 359422.75 | 487892.22 | 359878.22 |
| DCTD | P32321-2 | 0 | 0 | 0 | 0 | 0 |
| DCTN1 | Q14203-3 | 303277.866 | 224991.86 | 242321.42 | 370939.182 | 279277.44 |
| DCTN2 | Q13561 | 1210473.4 | 406462.28 | 1182541.4 | 850960.94 | 444203.06 |
| DCTN2 | Q13561-2 | 148964.432 | 93953.69 | 69065.59 | 78171.484 | 71587.82 |
| DCTN3 | O75935-3 | 0 | 0 | 0 | 0 | 0 |
| DCTN4 | Q9UJW0-3 | 176055.11 | 137076.66 | 162781.67 | 234138.88 | 172000.9 |
| DCTN4 | Q9UJW0-2 | 0 | 0 | 0 | 0 | 0 |
| DCTN5 | Q9BTE1-2 | 0 | 0 | 0 | 0 | 0 |
| DCTN6 | O00399 | 237504.75 | 0 | 199556.34 | 170959.6 | 90586.84 |
| DCTPP1 | Q9H773 | 0 | 0 | 0 | 0 | 0 |
| DCUN1D1 | Q96GG9 | 289886.22 | 0 | 209654.05 | 286840.62 | 318231 |
| DCX | O43602-2 | 175597.737 | 110961.32 | 171091.8 | 363253.49 | 280465.82 |
| DCXR | Q7Z4W1 | 0 | 0 | 0 | 0 | 0 |
| DDAH1 | O94760 | 360613.97 | 487112.38 | 222597.27 | 280987.3 | 158309.02 |
| DDAH2 | O95865 | 7578817.8 | 1484010.02 | 3025964.5 | 1220954.1 | 1281687.4 |
| DDB1 | Q16531 | 347082.048 | 271221.4 | 297300.12 | 288824.846 | 202778.643 |
| DDI2 | Q5TDH0-3 | 0 | 0 | 120619.484 | 0 | 131255.95 |
| DDO | Q99489-3 | 0 | 0 | 0 | 0 | 0 |
| DDOST | P39656 | 472796.035 | 598041.47 | 772331.53 | 585118.986 | 393951.234 |
| DDRGK1 | Q96HY6 | 192496.89 | 37989.367 | 163114.046 | 282253.252 | 252518.553 |
| DDT | P30046 | 653201.25 | 315938.75 | 565128.4 | 382733.5 | 265097.44 |

| Gene | ID | s1_16 | s2_21 | s2_22 | s2_23 | s3_31 |
|---|---|---|---|---|---|---|
| DDX1 | Q92499 | 916581.37 | 185961.33 | 742448.56 | 859081.44 | 675338.74 |
| DDX10 | Q13206 | 0 | 0 | 0 | 0 | 0 |
| DDX17 | Q92841 | 1389257.02 | 1581553.01 | 1785897.36 | 946247.69 | 335706.78 |
| DDX18 | Q9NVP1 | 0 | 0 | 155989.84 | 199079.31 | 117093.93 |
| DDX19A | Q9NUU7 | 421148.35 | 1800567 | 351700.53 | 366625.88 | 215341.33 |
| DDX19B | Q9UMR2 | 337342.373 | 1751369 | 348335.1 | 347912.56 | 210755.19 |
| DDX20 | Q9UHI6 | 0 | 0 | 0 | 0 | 0 |
| DDX21 | Q9NR30-2 | 106400.85 | 83611.664 | 165109.83 | 0 | 0 |
| DDX23 | Q9BUQ8 | 63228.62 | 414715.3 | 165072.28 | 105778.92 | 0 |
| DDX24 | Q9GZR7-2 | 0 | 0 | 0 | 0 | 0 |
| DDX27 | Q96GQ7 | 108792.98 | 98893.16 | 93251.836 | 0 | 0 |
| DDX31 | Q9H8H2 | 0 | 0 | 0 | 0 | 0 |
| DDX31 | Q9H8H2-2 | 0 | 0 | 0 | 0 | 0 |
| DDX39A | O00148 | 1868478.23 | 3915904.2 | 1388141.8 | 905984.06 | 400177.38 |
| DDX39B | Q13838-2 | 2161278.78 | 1069643 | 1557474.8 | 1307945.9 | 786405.1 |
| DDX3X | O00571 | 552486.88 | 370744.34 | 572877.14 | 489480 | 339129.61 |
| DDX3Y | O15523 | 341246.42 | 321705.27 | 522310.51 | 517744.07 | 323308.246 |
| DDX41 | Q9UJV9 | 0 | 0 | 0 | 0 | 0 |
| DDX42 | Q86XP3 | 198149.93 | 216361.03 | 271636.72 | 265309.2 | 180467.02 |
| DDX42 | Q86XP3-2 | 45778.06 | 0 | 0 | 0 | 0 |
| DDX46 | Q7L014 | 248180.582 | 111165.836 | 97586.63 | 136483.6 | 54750.953 |
| DDX47 | Q9H0S4-2 | 58689.105 | 0 | 21995.393 | 0 | 0 |
| DDX5 | P17844 | 1008859.12 | 1502399.54 | 864984.75 | 536260.575 | 185010.77 |
| DDX50 | Q9BQ39 | 92774.95 | 0 | 339588.62 | 0 | 0 |
| DDX52 | Q9Y2R4 | 0 | 0 | 249963.3 | 508150.25 | 0 |
| DDX54 | Q8TDD1-2 | 0 | 0 | 0 | 0 | 0 |
| DDX56 | Q9NY93-2 | 0 | 0 | 0 | 0 | 0 |
| DDX6 | P26196 | 685487.239 | 408637.56 | 313552.7 | 232775.62 | 155686.35 |
| DECR1 | Q16698-2 | 589673.48 | 436140.5 | 341566.22 | 316451.78 | 221637.47 |
| DEFA1 | P59665 | 0 | 0 | 0 | 0 | 0 |
| DEFA4 | P12838 | 0 | 0 | 0 | 0 | 0 |
| DEGS1 | O15121 | 0 | 0 | 43299.68 | 0 | 0 |
| DEK | P35659 | 485500.77 | 872034.25 | 1034381.9 | 215854.97 | 0 |
| DENND10 | Q8TCE6 | 0 | 0 | 0 | 0 | 0 |
| DENND2A | Q9ULE3-2 | 0 | 0 | 0 | 0 | 0 |
| DENND4C | Q5VZ89-3 | 0 | 0 | 0 | 0 | 0 |
| DENR | O43583 | 403584.86 | 119890.36 | 287714.34 | 285472.84 | 139057.9 |
| DEPDC5 | O75140-1 | 0 | 0 | 0 | 0 | 0 |
| DEPTOR | Q8TB45 | 0 | 0 | 0 | 0 | 0 |
| DERA | Q9Y315 | 225749.2 | 0 | 125124.39 | 120704.21 | 114775.125 |
| DERL1 | Q9BUN8-2 | 0 | 0 | 0 | 0 | 0 |
| DERL2 | Q9GZP9 | 0 | 311776.94 | 0 | 0 | 0 |
| DES | P17661 | 1176558.14 | 3184132.264 | 2567046.53 | 2981754.7 | 3209229.31 |

| Gene | ID | s1_16 | s2_21 | s2_22 | s2_23 | s3_31 |
|---|---|---|---|---|---|---|
| DESI2 | Q9BSY9 | 0 | 0 | 0 | 0 | 0 |
| DFFA | O00273 | 338434.28 | 171190.34 | 282752.75 | 154950.62 | 79978.25 |
| DFFB | O76075-2 | 0 | 0 | 0 | 0 | 0 |
| DGAT1 | O75907 | 0 | 0 | 0 | 0 | 0 |
| DGKA | P23743 | 0 | 0 | 0 | 0 | 0 |
| DGLUCY | Q7Z3D6-2 | 0 | 0 | 28239.502 | 104392.695 | 0 |
| DGUOK | Q16854-2 | 0 | 0 | 0 | 0 | 0 |
| DHCR24 | Q15392-2 | 0 | 0 | 0 | 0 | 0 |
| DHCR7 | Q9UBM7 | 0 | 0 | 28755.355 | 0 | 0 |
| DHFR | P00374-2 | 412158.03 | 0 | 240702.81 | 0 | 0 |
| DHPS | P49366-2 | 0 | 0 | 0 | 0 | 0 |
| DHRS1 | Q96LJ7 | 0 | 0 | 60783.574 | 0 | 0 |
| DHRS11 | Q6UWP2 | 0 | 0 | 0 | 0 | 0 |
| DHRS4L2 | Q6PKH6-2 | 0 | 0 | 0 | 0 | 0 |
| DHRS7 | Q9Y394-2 | 192605.67 | 42643.934 | 171031.31 | 257706.138 | 155734.77 |
| DHRS7B | Q6IAN0 | 0 | 0 | 0 | 0 | 0 |
| DHRS7C | A6NNS2-2 | 0 | 0 | 0 | 0 | 0 |
| DHTKD1 | Q96HY7 | 0 | 0 | 0 | 0 | 0 |
| DHX15 | O43143 | 807657.16 | 1093702.13 | 1040204.63 | 783744.614 | 661397.19 |
| DHX16 | O60231 | 0 | 0 | 110553.05 | 0 | 0 |
| DHX29 | Q7Z478 | 0 | 0 | 80391.76 | 95537.445 | 0 |
| DHX30 | Q7L2E3-2 | 0 | 0 | 94438.28 | 0 | 0 |
| DHX36 | Q9H2U1-3 | 0 | 0 | 122188.83 | 0 | 62318.168 |
| DHX38 | Q92620 | 37757.785 | 0 | 112650.555 | 0 | 30815.158 |
| DHX40 | Q8IX18-2 | 0 | 0 | 0 | 0 | 0 |
| DHX57 | Q6P158 | 0 | 0 | 0 | 0 | 0 |
| DHX8 | Q14562 | 0 | 0 | 0 | 0 | 0 |
| DHX9 | Q08211 | 957157.9 | 689524.192 | 1283333.276 | 892865.594 | 698197.44 |
| DIABLO | Q9NR28-2 | 0 | 363415.97 | 295858 | 0 | 0 |
| DIAPH1 | O60610-2 | 0 | 0 | 108862.09 | 0 | 101185.164 |
| DIAPH3 | Q9NSV4-2 | 0 | 0 | 0 | 0 | 0 |
| DICER1 | Q9UPY3 | 0 | 0 | 0 | 0 | 0 |
| DIDO1 | Q9BTC0 | 0 | 0 | 0 | 0 | 0 |
| DIMT1 | Q9UNQ2 | 0 | 0 | 0 | 0 | 0 |
| DIP2A | Q14689-5 | 0 | 0 | 0 | 0 | 0 |
| DIP2B | Q9P265 | 0 | 0 | 0 | 75419.484 | 0 |
| DIP2C | Q9Y2E4 | 0 | 0 | 0 | 0 | 0 |
| DIS3 | Q9Y2L1 | 0 | 0 | 89818.96 | 0 | 0 |
| DIS3 | Q9Y2L1-2 | 0 | 0 | 0 | 0 | 0 |
| DIS3L2 | Q8IYB7-2 | 0 | 0 | 0 | 0 | 0 |
| DKC1 | O60832 | 49573.51 | 191191.52 | 193773.2 | 176542.56 | 90648.07 |
| DKC1 | O60832-2 | 0 | 0 | 0 | 0 | 0 |
| DLAT | P10515 | 67269.22 | 342186.57 | 308804.32 | 360371.46 | 446022.48 |

| Gene | ID | s1_16 | s2_21 | s2_22 | s2_23 | s3_31 |
|---|---|---|---|---|---|---|
| DLD | P09622 | 988971.3 | 294398.12 | 756524.3 | 685823.06 | 666057.75 |
| DLD | P09622-3 | 35075.457 | 0 | 0 | 0 | 0 |
| DLD | P09622-2 | 32588.379 | 0 | 0 | 0 | 0 |
| DLG1 | Q12959-2 | 108535.58 | 0 | 96111.484 | 150341.23 | 98297.86 |
| DLG1 | Q12959-3 | 108535.58 | 0 | 96111.484 | 150341.23 | 98297.86 |
| DLG3 | Q92796-2 | 172156.67 | 0 | 0 | 0 | 0 |
| DLGAP4 | Q9Y2H0-1 | 0 | 0 | 146060.16 | 0 | 0 |
| DLST | P36957 | 792775.408 | 314143.22 | 765891.06 | 386291 | 465767.75 |
| DLST | P36957-2 | 0 | 0 | 0 | 0 | 0 |
| DMAC1 | Q96GE9-2 | 0 | 0 | 0 | 0 | 0 |
| DMAC2L | Q99766 | 0 | 0 | 0 | 0 | 0 |
| DMAP1 | Q9NPF5 | 41535.688 | 0 | 49118.047 | 0 | 0 |
| DMD | P11532-11 | 0 | 0 | 63509.133 | 129414.57 | 39001.64 |
| DMD | P11532 | 0 | 0 | 0 | 58800.12 | 66799.805 |
| DMKN | Q6E0U4-16 | 0 | 0 | 0 | 0 | 0 |
| DMPK | Q09013-11 | 0 | 0 | 0 | 0 | 0 |
| DMTN | Q08495-2 | 0 | 0 | 0 | 0 | 0 |
| DNAAF5 | Q86Y56 | 52447.9 | 0 | 155491.64 | 110170.02 | 99519.36 |
| DNAJA1 | P31689 | 313497.212 | 502029.38 | 201642.02 | 308120.57 | 246252.995 |
| DNAJA2 | O60884 | 622030.24 | 395767.78 | 325229.9 | 564347.615 | 487360.47 |
| DNAJA3 | Q96EY1 | 0 | 0 | 0 | 0 | 51047.98 |
| DNAJA3 | Q96EY1-2 | 0 | 0 | 0 | 0 | 51049.992 |
| DNAJA4 | Q8WW22-2 | 0 | 0 | 0 | 0 | 0 |
| DNAJB1 | P25685 | 67253.836 | 354551.7 | 164333.39 | 120594.84 | 0 |
| DNAJB1 | P25685-2 | 50768.277 | 0 | 0 | 0 | 0 |
| DNAJB11 | Q9UBS4 | 191608.867 | 305373.28 | 228253.65 | 137457.9 | 0 |
| DNAJB2 | P25686-2 | 0 | 0 | 0 | 0 | 0 |
| DNAJB4 | Q9UDY4 | 0 | 0 | 104717.71 | 120446.65 | 0 |
| DNAJB5 | O75953-4 | 0 | 0 | 0 | 0 | 0 |
| DNAJB6 | O75190-3 | 0 | 0 | 66140.49 | 0 | 0 |
| DNAJB6 | O75190 | 59887.945 | 0 | 0 | 52102.84 | 47823.496 |
| DNAJC10 | Q8IXB1 | 29014.127 | 0 | 347822.1 | 328781.374 | 203015.074 |
| DNAJC10 | Q8IXB1-2 | 0 | 0 | 0 | 0 | 0 |
| DNAJC11 | Q9NVH1-3 | 0 | 44802.97 | 61736.145 | 56501.734 | 61982.914 |
| DNAJC11 | Q9NVH1-2 | 0 | 0 | 0 | 0 | 0 |
| DNAJC13 | O75165 | 0 | 83877.13 | 112796.91 | 174609.475 | 94328.38 |
| DNAJC14 | Q6Y2X3 | 0 | 0 | 0 | 0 | 0 |
| DNAJC16 | Q9Y2G8 | 0 | 0 | 0 | 0 | 0 |
| DNAJC17 | Q9NVM6 | 306383.75 | 0 | 157249.03 | 147255.47 | 90205.71 |
| DNAJC19 | Q96DA6 | 0 | 0 | 0 | 0 | 0 |
| DNAJC2 | Q99543 | 0 | 0 | 0 | 0 | 0 |
| DNAJC3 | Q13217 | 238945.36 | 0 | 148329.67 | 159484.64 | 133198.36 |
| DNAJC5 | Q9H3Z4 | 0 | 0 | 46370.395 | 120841.055 | 92707.73 |

| Gene | ID | s1_16 | s2_21 | s2_22 | s2_23 | s3_31 |
|---|---|---|---|---|---|---|
| DNAJC7 | Q99615 | 215658.19 | 0 | 120323.17 | 183277.27 | 156455.84 |
| DNAJC8 | O75937 | 631093.2 | 0 | 253867.62 | 284949.84 | 171260.67 |
| DNAJC9 | Q8WXX5 | 723916.51 | 0 | 341200.22 | 316744.5 | 212787.31 |
| DNASE1L1 | P49184 | 0 | 0 | 0 | 0 | 0 |
| DNM1 | Q05193-3 | 194280.417 | 330096.03 | 169347.31 | 152980.11 | 128400.414 |
| DNM1L | O00429-6 | 185856.33 | 181905.95 | 263324.88 | 327390.1 | 269450.7 |
| DNM1L | O00429-2 | 0 | 0 | 0 | 42087.137 | 0 |
| DNM2 | P50570-2 | 152460.206 | 420321.273 | 261860.64 | 294235.486 | 286954.494 |
| DNM2 | P50570-3 | 79417.984 | 395709.84 | 273899.72 | 246267.47 | 223582.27 |
| DNMBP | Q6XZF7 | 0 | 0 | 0 | 0 | 0 |
| DNMT1 | P26358-2 | 197624.354 | 0 | 79526.734 | 0 | 88897.44 |
| DNMT3A | Q9Y6K1 | 0 | 0 | 58925.95 | 0 | 0 |
| DNPEP | Q9ULA0 | 0 | 0 | 124268.82 | 120098.2 | 0 |
| DNPH1 | O43598 | 190914.48 | 181796.47 | 138637.28 | 136058.72 | 0 |
| DNTTIP1 | Q9H147 | 0 | 0 | 0 | 65351.855 | 0 |
| DNTTIP2 | Q5QJE6 | 0 | 0 | 56189.793 | 0 | 0 |
| DOCK1 | Q14185 | 0 | 103203.81 | 97809.94 | 103563.91 | 106293.54 |
| DOCK7 | Q96N67-3 | 0 | 0 | 0 | 0 | 0 |
| DOCK7 | Q96N67-2 | 0 | 32519.44 | 35509.35 | 32942.703 | 29319.588 |
| DOCK9 | Q9BZ29-3 | 0 | 0 | 0 | 0 | 0 |
| DOLPP1 | Q86YN1 | 0 | 0 | 0 | 0 | 0 |
| DPAGT1 | Q9H3H5-2 | 0 | 0 | 0 | 0 | 0 |
| DPF2 | Q92785 | 438563.418 | 356014.34 | 352201.03 | 192277.19 | 104406.4 |
| DPH5 | Q9H2P9-2 | 0 | 0 | 0 | 0 | 80393.08 |
| DPH6 | Q7L8W6 | 0 | 0 | 0 | 0 | 0 |
| DPM1 | O60762 | 0 | 0 | 114617.836 | 168761.394 | 41102.613 |
| DPP3 | Q9NY33 | 172450.73 | 267514.66 | 150337.48 | 153433.56 | 180202.16 |
| DPP4 | P27487 | 0 | 0 | 0 | 0 | 0 |
| DPP7 | Q9UHL4 | 0 | 0 | 0 | 0 | 0 |
| DPP9 | Q86TI2-2 | 0 | 0 | 0 | 0 | 0 |
| DPT | Q07507 | 0 | 87951.49 | 0 | 124739.69 | 245691.96 |
| DPY19L1 | Q2PZI1 | 0 | 59117.54 | 145564.79 | 40831.656 | 44398.164 |
| DPY19L3 | Q6ZPD9 | 0 | 0 | 52992.855 | 0 | 0 |
| DPY19L4 | Q7Z388 | 0 | 0 | 0 | 0 | 0 |
| DPY30 | Q9C005 | 0 | 0 | 0 | 0 | 0 |
| DPYD | Q12882 | 0 | 0 | 0 | 0 | 0 |
| DPYS | Q14117 | 0 | 0 | 0 | 0 | 0 |
| DPYSL2 | Q16555 | 2087263.94 | 1079422.09 | 2399739.617 | 2235041.586 | 1232230.01 |
| DPYSL3 | Q14195-2 | 673289.263 | 854167.447 | 1745818.838 | 1780879.7 | 978232.33 |
| DPYSL4 | O14531 | 329269.59 | 432537.3 | 181567.61 | 0 | 0 |
| DPYSL5 | Q9BPU6 | 169150.4 | 225189.58 | 116053.9 | 266070.03 | 187271.38 |
| DR1 | Q01658 | 218247.19 | 0 | 237979.62 | 155212.66 | 0 |
| DRAP1 | Q14919-2 | 0 | 0 | 55385.86 | 0 | 76558.61 |

| Gene | ID | s1_16 | s2_21 | s2_22 | s2_23 | s3_31 |
|---|---|---|---|---|---|---|
| DRG1 | Q9Y295 | 197545.45 | 98535.05 | 196851.69 | 204095.33 | 187318.14 |
| DRG2 | P55039 | 0 | 0 | 56495.508 | 0 | 0 |
| DSC1 | Q08554-2 | 129899.32 | 0 | 0 | 0 | 0 |
| DSC2 | Q02487-2 | 0 | 0 | 16245.742 | 32110.006 | 47080.082 |
| DSC3 | Q14574-2 | 0 | 0 | 27243.117 | 34140.312 | 106945.73 |
| DSG1 | Q02413 | 373829.966 | 0 | 0 | 0 | 22920.916 |
| DSG2 | Q14126 | 0 | 0 | 32172.957 | 26350.129 | 36629.42 |
| DSG3 | P32926 | 0 | 0 | 0 | 0 | 40169.598 |
| DSP | P15924 | 494439.33 | 58362.906 | 125187.93 | 158164.52 | 386131.72 |
| DSPP | Q9NZW4 | 0 | 0 | 0 | 0 | 0 |
| DST | Q03001 | 0 | 0 | 36330.78 | 36935.484 | 41720.855 |
| DSTN | P60981 | 740716.445 | 577418.56 | 742524.2 | 906474.25 | 886028.7 |
| DSTN | P60981-2 | 0 | 0 | 0 | 0 | 0 |
| DTD1 | Q8TEA8 | 135072.36 | 0 | 86893.53 | 199166.25 | 198580.84 |
| DTD2 | Q96FN9 | 0 | 0 | 0 | 0 | 0 |
| DTNA | Q9Y4J8-12 | 0 | 0 | 65445.746 | 0 | 0 |
| DTNA | Q9Y4J8-13 | 0 | 0 | 0 | 0 | 0 |
| DTNA | Q9Y4J8 | 0 | 0 | 0 | 0 | 0 |
| DTYMK | P23919-2 | 256385.25 | 164806.14 | 163882.5 | 0 | 0 |
| DUPD1 | Q68J44 | 0 | 0 | 0 | 0 | 0 |
| DUS2 | Q9NX74 | 0 | 0 | 0 | 0 | 0 |
| DUSP12 | Q9UNI6 | 105711.31 | 0 | 105665.78 | 0 | 0 |
| DUSP23 | Q9BVJ7 | 0 | 0 | 0 | 0 | 0 |
| DUSP27 | Q5VZP5 | 0 | 0 | 0 | 0 | 0 |
| DUSP28 | Q4G0W2 | 0 | 0 | 0 | 0 | 0 |
| DUSP3 | P51452 | 0 | 0 | 155337.7 | 204694.11 | 122876.99 |
| DUSP8 | Q13202 | 0 | 0 | 0 | 0 | 0 |
| DUT | P33316 | 1480337.5 | 362953.5 | 965300.56 | 566016.06 | 363058.53 |
| DUT | P33316-2 | 93444.78 | 0 | 0 | 0 | 0 |
| DVL2 | O14641 | 35219.145 | 0 | 0 | 0 | 0 |
| DYNC1H1 | Q14204 | 438670.763 | 265689.77 | 576645.2 | 599450.87 | 632196.258 |
| DYNC1I1 | O14576-2 | 0 | 0 | 0 | 0 | 0 |
| DYNC1I2 | Q13409-2 | 393271.102 | 942289 | 420471.9 | 369383 | 405616.62 |
| DYNC1I2 | Q13409 | 0 | 0 | 0 | 0 | 0 |
| DYNC1LI1 | Q9Y6G9 | 154367.43 | 348912.47 | 137112.45 | 131957.33 | 88263.42 |
| DYNC1LI2 | O43237 | 248493.734 | 247864.84 | 234093.95 | 312543.306 | 139465.77 |
| DYNC2H1 | Q8NCM8-2 | 0 | 0 | 0 | 0 | 0 |
| DYNLL1 | P63167 | 232401.38 | 593301.14 | 518655.95 | 255782.94 | 61790.895 |
| DYNLL2 | Q96FJ2 | 69589.25 | 334106.84 | 166575.4 | 0 | 0 |
| DYNLRB1 | Q9NP97 | 95211.265 | 129629.766 | 185542.69 | 0 | 198944.27 |
| DYNLT1 | P63172 | 0 | 163561.52 | 135804.23 | 0 | 0 |
| DYSF | O75923-2 | 0 | 36223.496 | 161398.998 | 248591.75 | 250442.558 |
| EARS2 | Q5JPH6-2 | 0 | 0 | 0 | 0 | 0 |

| Gene | ID | s1_16 | s2_21 | s2_22 | s2_23 | s3_31 |
| --- | --- | --- | --- | --- | --- | --- |
| EBF1 | Q9UH73 | 45636.344 | 87386.336 | 77998.96 | 85218.35 | 66940.15 |
| EBF2 | Q9HAK2 | 61611.44 | 212050.83 | 99130.734 | 175806.394 | 68692.234 |
| EBF3 | Q9H4W6-2 | 219333.89 | 383182.4 | 293384.53 | 0 | 0 |
| EBF3 | Q9H4W6 | 95512.5 | 126366.57 | 122180.64 | 108371.56 | 80287.87 |
| EBNA1BP2 | Q99848 | 0 | 0 | 0 | 0 | 0 |
| EBP | Q15125 | 0 | 0 | 0 | 0 | 0 |
| ECE1 | P42892 | 0 | 0 | 0 | 0 | 0 |
| ECH1 | Q13011 | 1178286.366 | 754112.8 | 649486 | 528944 | 495568.72 |
| ECHDC1 | Q9NTX5-2 | 691449.1 | 0 | 126282.31 | 0 | 0 |
| ECHDC2 | Q86YB7 | 0 | 0 | 0 | 0 | 0 |
| ECHDC3 | Q96DC8 | 0 | 0 | 57401.887 | 0 | 0 |
| ECHS1 | P30084 | 627979.74 | 495746.34 | 548894.7 | 581652.3 | 318281.9 |
| ECI1 | P42126 | 499597.5 | 517239.7 | 441594.53 | 353839.12 | 159578.9 |
| ECI1 | P42126-2 | 0 | 0 | 0 | 0 | 0 |
| ECI2 | O75521-2 | 144726.53 | 0 | 209404.92 | 0 | 81818.41 |
| ECM1 | Q16610-4 | 0 | 0 | 38028.47 | 0 | 39328.742 |
| ECM2 | O94769 | 0 | 0 | 0 | 0 | 41117.91 |
| ECPAS | Q5VYK3 | 0 | 0 | 90761.625 | 143474.38 | 118049.99 |
| ECSIT | Q9BQ95 | 0 | 0 | 0 | 0 | 0 |
| EDC3 | Q96F86 | 0 | 0 | 0 | 0 | 43067.953 |
| EDC4 | Q6P2E9 | 39127.45 | 103185.643 | 228764.242 | 106552.499 | 110472.64 |
| EDF1 | O60869-2 | 0 | 0 | 0 | 0 | 0 |
| EDIL3 | O43854-2 | 0 | 57782.16 | 56663.965 | 0 | 0 |
| EEA1 | Q15075 | 272044.47 | 51398.965 | 321712.9 | 397174.5 | 279849.7 |
| EEF1A1 | P68104 | 8383027.3 | 8437477.39 | 9889370.69 | 6639866.77 | 3415012.464 |
| EEF1A1P5 | Q5VTE0 | 5984514.5 | 7716131 | 9498552 | 6343385 | 3012514 |
| EEF1A2 | Q05639 | 12206267 | 22003150.64 | 4376444.15 | 3056737.94 | 2229626.18 |
| EEF1AKMT2 | Q5JPI9 | 0 | 0 | 0 | 0 | 0 |
| EEF1AKNMT | Q8N6R0-3 | 0 | 0 | 0 | 0 | 0 |
| EEF1B2 | P24534 | 1213674.11 | 1739402 | 1471904.2 | 787732.44 | 303674.75 |
| EEF1D | P29692 | 619493.89 | 1695602.4 | 610313.56 | 337014.94 | 351897 |
| EEF1D | P29692-3 | 282926.25 | 1666576.2 | 562695.1 | 339208.6 | 353479.28 |
| EEF1D | P29692-2 | 0 | 0 | 0 | 0 | 0 |
| EEF1E1 | O43324 | 312428.2 | 130309.62 | 362615.72 | 315045.25 | 200954.97 |
| EEF1G | P26641 | 965757.567 | 1300128.31 | 1159493.1 | 573553.44 | 387339.16 |
| EEF2 | P13639 | 1862288.02 | 1178835.457 | 2026594.664 | 2315250.143 | 2122092.23 |
| EEFSEC | P57772 | 102638.55 | 0 | 98890.984 | 0 | 0 |
| EFEMP1 | Q12805-2 | 29761.879 | 427627.544 | 188483.572 | 187658.869 | 156638.111 |
| EFEMP2 | O95967 | 412158.75 | 339071.91 | 201181.695 | 189965.168 | 127807.026 |
| EFHD1 | Q9BUP0 | 0 | 0 | 145288.86 | 133337.06 | 0 |
| EFHD2 | Q96C19 | 120711.28 | 296605.66 | 402489 | 118100.43 | 0 |
| EFL1 | Q7Z2Z2 | 0 | 0 | 245273.16 | 0 | 0 |
| EFNB1 | P98172 | 0 | 0 | 0 | 0 | 0 |

| Gene | ID | s1_16 | s2_21 | s2_22 | s2_23 | s3_31 |
|---|---|---|---|---|---|---|
| EFR3A | Q14156-2 | 0 | 0 | 0 | 0 | 0 |
| EFTUD2 | Q15029 | 755754.9 | 356700.44 | 637627.75 | 818400.3 | 534993.44 |
| EFTUD2 | Q15029-2 | 98566.047 | 125633.16 | 71956.823 | 120514.967 | 106240.623 |
| EGFL7 | Q9UHF1 | 0 | 0 | 0 | 0 | 0 |
| EGFLAM | Q63HQ2-2 | 0 | 0 | 0 | 0 | 0 |
| EGFR | P00533 | 0 | 0 | 75765.71 | 72788.31 | 0 |
| EGFR | P00533-3 | 0 | 0 | 15099.978 | 0 | 0 |
| EGLN1 | Q9GZT9-2 | 0 | 0 | 0 | 0 | 0 |
| EHBP1 | Q8NDI1-2 | 0 | 0 | 0 | 0 | 0 |
| EHBP1L1 | Q8N3D4 | 0 | 0 | 89803.836 | 118426.516 | 161865.93 |
| EHD1 | Q9H4M9 | 266942.5 | 232682.45 | 212213.61 | 513723.78 | 515756.25 |
| EHD2 | Q9NZN4 | 0 | 196414.16 | 109463.36 | 227741.98 | 202701.58 |
| EHD2 | Q9NZN4-2 | 0 | 0 | 0 | 0 | 0 |
| EHD4 | Q9H223 | 0 | 0 | 112042.94 | 162996.48 | 148876 |
| EHMT1 | Q9H9B1 | 51155.035 | 0 | 0 | 0 | 46865.77 |
| EHMT2 | Q96KQ7 | 0 | 0 | 121274.66 | 0 | 0 |
| EHMT2 | Q96KQ7-2 | 28327.824 | 0 | 0 | 0 | 45828.496 |
| EI24 | O14681 | 0 | 0 | 0 | 0 | 0 |
| EIF1 | P41567 | 156682.22 | 0 | 160931.6 | 284550.44 | 105404.02 |
| EIF1AX | P47813 | 391382.46 | 313336.8 | 189303.77 | 192034.56 | 0 |
| EIF1B | O60739 | 0 | 0 | 124908.586 | 0 | 0 |
| EIF2A | Q9BY44-3 | 0 | 0 | 130639.67 | 130107.51 | 0 |
| EIF2AK2 | P19525 | 305642.073 | 100768.625 | 151001.08 | 217921.28 | 142574.02 |
| EIF2AK4 | Q9P2K8-2 | 0 | 0 | 0 | 0 | 0 |
| EIF2B1 | Q14232 | 262172.97 | 100117.68 | 189390.38 | 239638.7 | 142258.73 |
| EIF2B2 | P49770 | 0 | 0 | 9159837 | 7045692.5 | 0 |
| EIF2B3 | Q9NR50-2 | 0 | 0 | 65480.023 | 0 | 106678.68 |
| EIF2B4 | Q9UI10 | 0 | 0 | 97943.36 | 113362.39 | 0 |
| EIF2B5 | Q13144 | 0 | 0 | 0 | 0 | 0 |
| EIF2D | P41214-2 | 0 | 0 | 0 | 247837.27 | 220198.2 |
| EIF2S1 | P05198 | 860794.616 | 229982.52 | 418567.88 | 359633.34 | 390294.84 |
| EIF2S2 | P20042 | 252658 | 286604.4 | 389929.03 | 217406.75 | 152625.28 |
| EIF2S3 | P41091 | 617150.95 | 226601.61 | 623244.1 | 537842.25 | 529493.56 |
| EIF3A | Q14152 | 296073.743 | 248426.86 | 696907.47 | 723957.03 | 397705.53 |
| EIF3B | P55884-2 | 346785.88 | 204379.1 | 341176.4 | 381342.12 | 324856.94 |
| EIF3CL | B5ME19 | 32115.385 | 655738.94 | 294559.62 | 230723.47 | 271283.44 |
| EIF3D | O15371-3 | 210500.98 | 285802.1 | 330268.72 | 376276.786 | 266390.716 |
| EIF3D | O15371-2 | 26166.22 | 0 | 0 | 0 | 0 |
| EIF3E | P60228 | 0 | 201680.78 | 132792.03 | 212038.05 | 165208.61 |
| EIF3F | O00303 | 244847.327 | 305392.97 | 334290.34 | 199272.47 | 111275.32 |
| EIF3G | O75821 | 415980.038 | 171017.08 | 486988.03 | 267462.28 | 167541.95 |
| EIF3H | O15372 | 359546.93 | 0 | 321029.78 | 518344 | 302082.28 |
| EIF3I | Q13347 | 513346.7 | 122987.19 | 441037.38 | 577277.54 | 424371.89 |

| Gene | ID | s1_16 | s2_21 | s2_22 | s2_23 | s3_31 |
|---|---|---|---|---|---|---|
| EIF3J | O75822-3 | 222022.116 | 315673 | 254188.94 | 139669.34 | 61185.44 |
| EIF3K | Q9UBQ5 | 398480.62 | 180742.73 | 402191.44 | 256144.33 | 237785.27 |
| EIF3K | Q9UBQ5-2 | 0 | 0 | 0 | 0 | 0 |
| EIF3L | Q9Y262-2 | 165071.621 | 576221.306 | 504065.212 | 286705.84 | 131308.94 |
| EIF3M | Q7L2H7 | 402300.67 | 277882.84 | 621018.4 | 503140.62 | 381716.25 |
| EIF4A1 | P60842 | 2527836.148 | 719374.964 | 2646527.5 | 2564006.83 | 1981307.9 |
| EIF4A2 | Q14240-2 | 1823765.68 | 644979.4 | 1858431.5 | 1688458 | 1597988.1 |
| EIF4A3 | P38919 | 583215.167 | 700537.44 | 773262.5 | 529192.9 | 526558.645 |
| EIF4B | P23588-2 | 94449.484 | 260964.92 | 182822.92 | 154381.56 | 111802.74 |
| EIF4B | P23588 | 0 | 0 | 0 | 0 | 0 |
| EIF4E | P06730-2 | 0 | 319018.03 | 236226.84 | 65111.316 | 0 |
| EIF4E2 | O60573-2 | 0 | 0 | 0 | 0 | 44533.41 |
| EIF4ENIF1 | Q9NRA8-3 | 0 | 0 | 0 | 0 | 0 |
| EIF4ENIF1 | Q9NRA8-2 | 0 | 0 | 0 | 0 | 0 |
| EIF4G1 | Q04637-3 | 64601.168 | 329499.704 | 272650.023 | 246146.003 | 166136.94 |
| EIF4G1 | Q04637 | 64601.168 | 52309.734 | 0 | 49642.68 | 0 |
| EIF4G2 | P78344 | 231469.32 | 460211.58 | 235917.8 | 279674.753 | 217493.91 |
| EIF4G3 | O43432-3 | 23853.53 | 0 | 158820.78 | 0 | 0 |
| EIF4H | Q15056-2 | 377186 | 249159.17 | 310773.03 | 452121.53 | 263882 |
| EIF5 | P55010 | 475073.03 | 146526.17 | 343405.22 | 310460.03 | 251920.3 |
| EIF5A | P63241-2 | 1353501.2 | 455553.9 | 1069852 | 1129984.4 | 1229290.2 |
| EIF5A | P63241 | 76046.586 | 0 | 0 | 0 | 0 |
| EIF5B | O60841 | 0 | 206746.06 | 179049.33 | 215413.97 | 159706.75 |
| EIF6 | P56537 | 741229.516 | 118202.66 | 286932.4 | 393366.78 | 426246.996 |
| EIPR1 | Q53HC9 | 0 | 0 | 0 | 0 | 0 |
| ELAC2 | Q9BQ52-4 | 0 | 0 | 0 | 0 | 0 |
| ELAC2 | Q9BQ52-2 | 0 | 0 | 0 | 0 | 0 |
| ELANE | P08246 | 0 | 0 | 0 | 0 | 0 |
| ELAVL1 | Q15717 | 692509.4 | 505501.28 | 308578.28 | 396929.38 | 214971.3 |
| ELAVL1 | Q15717-2 | 153996.437 | 63906.95 | 52916.184 | 45120.355 | 0 |
| ELAVL3 | Q14576-2 | 0 | 0 | 0 | 0 | 0 |
| ELAVL4 | P26378-4 | 0 | 0 | 0 | 0 | 0 |
| ELL2 | O00472-2 | 0 | 0 | 0 | 0 | 0 |
| ELMO1 | Q92556 | 0 | 0 | 0 | 0 | 0 |
| ELMO2 | Q96JJ3-3 | 93245.01 | 24708.363 | 95261.516 | 101944.47 | 0 |
| ELMOD2 | Q8IZ81 | 0 | 0 | 0 | 0 | 0 |
| ELN | P15502-10 | 0 | 128690.46 | 183589.75 | 104990.93 | 75982.79 |
| ELOA | Q14241 | 0 | 0 | 0 | 0 | 0 |
| ELOB | Q15370 | 37617.742 | 227923.06 | 144279.73 | 162119.872 | 45978.316 |
| ELOC | Q15369 | 784725.44 | 381489.56 | 984143.68 | 595090.88 | 177559.61 |
| ELOVL1 | Q9BW60-2 | 0 | 0 | 0 | 0 | 0 |
| ELOVL5 | Q9NYP7-2 | 0 | 0 | 0 | 0 | 0 |
| ELP1 | O95163 | 111244.17 | 0 | 415575.72 | 123199.19 | 0 |

| Gene | ID | s1_16 | s2_21 | s2_22 | s2_23 | s3_31 |
| --- | --- | --- | --- | --- | --- | --- |
| ELP2 | Q6IA86-2 | 0 | 0 | 0 | 0 | 0 |
| ELP3 | Q9H9T3-2 | 0 | 0 | 0 | 0 | 0 |
| ELP4 | Q96EB1-2 | 0 | 0 | 0 | 0 | 0 |
| EMC1 | Q8N766-2 | 0 | 27103.16 | 68464.056 | 35347.324 | 36689.047 |
| EMC10 | Q5UCC4-2 | 0 | 0 | 0 | 0 | 0 |
| EMC2 | Q15006 | 37014.043 | 0 | 0 | 0 | 0 |
| EMC3 | Q9P0I2-2 | 0 | 0 | 0 | 0 | 0 |
| EMC4 | Q5J8M3 | 0 | 0 | 0 | 0 | 0 |
| EMC7 | Q9NPA0 | 0 | 0 | 0 | 52908.34 | 76399.94 |
| EMC8 | O43402 | 0 | 0 | 0 | 54841.547 | 47528.812 |
| EMD | P50402 | 0 | 55789.168 | 39865.883 | 41546.973 | 41377.957 |
| EMG1 | Q92979 | 0 | 0 | 0 | 0 | 0 |
| EMILIN1 | Q9Y6C2 | 536343.32 | 1069401.43 | 1095991.306 | 871844.34 | 568091.65 |
| EMILIN2 | Q9BXX0 | 0 | 103814.018 | 41594.85 | 130121.614 | 134655.948 |
| EMILIN3 | Q9NT22 | 76137.871 | 342586.225 | 386476.75 | 281532.195 | 230962.9 |
| EML1 | O00423 | 0 | 0 | 107891.11 | 184916.7 | 97725.18 |
| EML1 | O00423-3 | 0 | 0 | 0 | 0 | 0 |
| EML2 | O95834-2 | 0 | 0 | 0 | 0 | 0 |
| EML3 | Q32P44-2 | 0 | 0 | 0 | 0 | 0 |
| EML4 | Q9HC35 | 213144.17 | 307561.2 | 208527.77 | 134235.75 | 80982.41 |
| EML4 | Q9HC35-2 | 138282.66 | 0 | 0 | 0 | 0 |
| EMP3 | P54852 | 0 | 0 | 0 | 0 | 0 |
| EMSY | Q7Z589-4 | 0 | 0 | 0 | 0 | 0 |
| ENAH | Q8N8S7-2 | 0 | 0 | 102705.86 | 0 | 0 |
| ENDOD1 | O94919 | 0 | 36253.703 | 156008.216 | 45076.035 | 71406.839 |
| ENDOG | Q14249 | 0 | 0 | 0 | 0 | 0 |
| ENG | P17813-2 | 0 | 0 | 0 | 0 | 0 |
| ENGASE | Q8NFI3 | 0 | 0 | 0 | 0 | 0 |
| ENO1 | P06733 | 48103518.14 | 16248591.52 | 45560538.87 | 41912524.3 | 21992583.7 |
| ENO2 | P09104 | 19207856 | 5206998 | 10930139 | 18955050 | 13094132 |
| ENO2 | P09104-2 | 625681.7 | 122012.56 | 164277.11 | 183829.98 | 137106.25 |
| ENO3 | P13929 | 13995632.66 | 3999452.97 | 5460666.75 | 8726826.67 | 6569531.37 |
| ENOPH1 | Q9UHY7 | 324335 | 655330.2 | 393340.44 | 369980.84 | 211092.92 |
| ENOPH1 | Q9UHY7-2 | 0 | 0 | 0 | 0 | 0 |
| ENOSF1 | Q7L5Y1-2 | 0 | 0 | 0 | 0 | 0 |
| ENPEP | Q07075 | 0 | 0 | 0 | 0 | 0 |
| ENPP1 | P22413 | 0 | 0 | 153878.135 | 192943.11 | 89316.62 |
| ENPP2 | Q13822-2 | 0 | 0 | 89347.45 | 159751.77 | 95032.17 |
| ENPP6 | Q6UWR7 | 0 | 0 | 120449.47 | 104143 | 85696.4 |
| ENPP7 | Q6UWV6 | 0 | 0 | 0 | 0 | 0 |
| ENSA | O43768-2 | 0 | 0 | 0 | 0 | 0 |
| ENTPD2 | Q9Y5L3-2 | 0 | 0 | 0 | 0 | 0 |
| ENTPD5 | O75356 | 0 | 0 | 0 | 0 | 0 |

| Gene | ID | s1_16 | s2_21 | s2_22 | s2_23 | s3_31 |
|---|---|---|---|---|---|---|
| ENY2 | Q9NPA8-2 | 0 | 0 | 0 | 0 | 0 |
| EOGT | Q5NDL2 | 0 | 0 | 0 | 0 | 0 |
| EOMES | O95936-2 | 0 | 0 | 0 | 0 | 0 |
| EOMES | O95936-4 | 0 | 0 | 0 | 0 | 0 |
| EP300 | Q09472 | 0 | 0 | 0 | 0 | 0 |
| EP400 | Q96L91-2 | 0 | 0 | 0 | 0 | 0 |
| EPB41 | P11171-2 | 378521.32 | 47571.324 | 123489.41 | 236211.97 | 319803.41 |
| EPB41L1 | Q9H4G0-4 | 233629.1 | 314790.62 | 165405.81 | 212807.77 | 136505.45 |
| EPB41L1 | Q9H4G0-2 | 0 | 0 | 0 | 68613.61 | 72444.055 |
| EPB41L2 | O43491 | 801744.354 | 790051.06 | 891882.36 | 736975.08 | 493708.214 |
| EPB41L2 | O43491-4 | 651207.2 | 664502.1 | 981751.8 | 639986.94 | 341703.56 |
| EPB41L3 | Q9Y2J2 | 385574.59 | 437291.03 | 513707.37 | 481319.63 | 289517.014 |
| EPB41L3 | Q9Y2J2-2 | 393100.676 | 438647.41 | 517709.365 | 474871.55 | 287795.83 |
| EPB41L3 | Q9Y2J2-4 | 49404.645 | 70410.5 | 61977.38 | 76560.7 | 79712.08 |
| EPB41L5 | Q9HCM4-3 | 0 | 0 | 0 | 0 | 0 |
| EPB42 | P16452-2 | 0 | 0 | 209321.57 | 0 | 72233.445 |
| EPDR1 | Q9UM22-3 | 0 | 0 | 94916.78 | 0 | 0 |
| EPHA2 | P29317 | 0 | 0 | 0 | 0 | 0 |
| EPHA4 | P54764-2 | 184096.7 | 0 | 587054.75 | 0 | 0 |
| EPHA7 | Q15375-2 | 0 | 0 | 0 | 0 | 0 |
| EPHB2 | P29323-2 | 0 | 99626.586 | 120019.336 | 114913.875 | 81528.91 |
| EPHB3 | P54753 | 228695.56 | 199090.34 | 310950.28 | 161513.69 | 0 |
| EPHB4 | P54760 | 232346.34 | 214062.47 | 269963.47 | 0 | 0 |
| EPHX1 | P07099 | 0 | 35732.47 | 274884.85 | 196279.477 | 125872.25 |
| EPHX2 | P34913-2 | 0 | 0 | 471058.38 | 0 | 0 |
| EPM2A | O95278-2 | 0 | 0 | 0 | 0 | 0 |
| EPM2A | O95278-4 | 0 | 0 | 0 | 0 | 0 |
| EPM2AIP1 | Q7L775 | 167991.92 | 30148.652 | 191003.432 | 34821.19 | 0 |
| EPN1 | Q9Y6I3-1 | 0 | 0 | 149445.73 | 0 | 0 |
| EPN1 | Q9Y6I3 | 31271.389 | 97879.19 | 92547.78 | 107551.28 | 82518.68 |
| EPPK1 | P58107 | 82717.614 | 208232.09 | 357353.28 | 380436.867 | 396840.514 |
| EPRS1 | P07814 | 191457.789 | 236989.98 | 300510.835 | 301025.653 | 198041.61 |
| EPS15 | P42566 | 0 | 64650.777 | 201825.337 | 213916.086 | 195335.25 |
| EPS15L1 | Q9UBC2-2 | 185149.79 | 77119.56 | 119947.05 | 59755.535 | 156573.69 |
| EPS8 | Q12929 | 0 | 0 | 0 | 0 | 0 |
| EPYC | Q99645 | 525472.75 | 612969.208 | 851756.024 | 1122222.093 | 0 |
| ERAP1 | Q9NZ08-2 | 0 | 0 | 207270.92 | 183755.77 | 133960.03 |
| ERAP2 | Q6P179 | 0 | 0 | 0 | 0 | 0 |
| ERBB2 | P04626-4 | 0 | 0 | 0 | 0 | 0 |
| ERBB2 | P04626-2 | 0 | 0 | 0 | 0 | 0 |
| ERBIN | Q96RT1-2 | 0 | 0 | 0 | 0 | 0 |
| ERC1 | Q8IUD2-2 | 172671.95 | 116888.77 | 78699.82 | 114027.375 | 137416.77 |
| ERCC2 | P18074 | 0 | 0 | 0 | 0 | 0 |

| Gene | ID | s1_16 | s2_21 | s2_22 | s2_23 | s3_31 |
|---|---|---|---|---|---|---|
| ERCC3 | P19447 | 0 | 0 | 63489.426 | 0 | 0 |
| ERCC4 | Q92889 | 0 | 0 | 0 | 0 | 0 |
| ERF | P50548-2 | 0 | 0 | 0 | 0 | 0 |
| ERG | P11308-5 | 0 | 0 | 0 | 0 | 0 |
| ERG28 | Q9UKR5 | 0 | 0 | 0 | 0 | 0 |
| ERGIC1 | Q969X5-2 | 0 | 0 | 275770.8 | 0 | 134195.38 |
| ERGIC1 | Q969X5 | 0 | 0 | 0 | 0 | 0 |
| ERGIC2 | Q96RQ1 | 0 | 38853.79 | 43320.24 | 35842.11 | 24495.275 |
| ERGIC3 | Q9Y282-2 | 0 | 0 | 0 | 0 | 0 |
| ERH | P84090 | 619508.64 | 731919.56 | 391531.75 | 193094.084 | 44193.22 |
| ERI3 | O43414-2 | 123595.52 | 0 | 148827.45 | 125674.555 | 62387.37 |
| ERLEC1 | Q96DZ1-2 | 0 | 83891.52 | 70327.8 | 46255.727 | 46260.87 |
| ERLIN1 | O75477 | 67137.1 | 245833.444 | 198149.804 | 412602.842 | 118261.197 |
| ERLIN2 | O94905 | 245468.98 | 275491.67 | 205580.136 | 292156.138 | 258468.293 |
| ERMP1 | Q7Z2K6 | 0 | 34218.26 | 35522.344 | 0 | 33991.82 |
| ERO1A | Q96HE7 | 174038 | 102586.9 | 250909.19 | 127903.07 | 0 |
| ERP29 | P30040 | 342918.12 | 561539.44 | 505089.62 | 312360.6 | 468014.97 |
| ERP44 | Q9BS26 | 400686.655 | 346635.53 | 373699.88 | 254600.38 | 120818.555 |
| ESD | P10768 | 802058.034 | 2428659.2 | 666359.8 | 508237 | 321601.5 |
| ESF1 | Q9H501 | 0 | 0 | 0 | 0 | 0 |
| ESS2 | Q96DF8 | 12091.822 | 0 | 0 | 44019.625 | 0 |
| ESYT1 | Q9BSJ8-2 | 268795.97 | 140290.41 | 285088.36 | 326066.806 | 317121.617 |
| ESYT2 | A0FGR8-6 | 0 | 84442.47 | 399184.56 | 82152.586 | 648449.45 |
| ETF1 | P62495-2 | 422592.75 | 67521.555 | 289009.7 | 308381.66 | 295872.34 |
| ETFA | P13804 | 806016.326 | 683132.3 | 621440.25 | 521925.06 | 420540.88 |
| ETFA | P13804-2 | 0 | 0 | 0 | 0 | 0 |
| ETFB | P38117-2 | 54853.543 | 271379.75 | 347606.9 | 105445.766 | 0 |
| ETFDH | Q16134 | 0 | 0 | 0 | 0 | 99949.625 |
| ETFDH | Q16134-3 | 0 | 0 | 0 | 0 | 0 |
| ETHE1 | O95571 | 0 | 0 | 93084.09 | 0 | 0 |
| EVA1B | Q9NVM1 | 0 | 0 | 0 | 0 | 0 |
| EVI5L | Q96CN4-2 | 0 | 0 | 0 | 0 | 0 |
| EVPL | Q92817 | 0 | 0 | 0 | 43926.586 | 143665.93 |
| EWSR1 | Q01844-3 | 512037.25 | 562124.984 | 340406.28 | 151589.416 | 62053.105 |
| EXOC1 | Q9NV70-2 | 0 | 0 | 0 | 0 | 0 |
| EXOC2 | Q96KP1 | 0 | 0 | 115760.1 | 0 | 0 |
| EXOC3 | O60645 | 0 | 0 | 0 | 0 | 0 |
| EXOC4 | Q96A65 | 0 | 0 | 78595.13 | 60411.535 | 0 |
| EXOC5 | O00471 | 0 | 0 | 0 | 0 | 0 |
| EXOC6B | Q9Y2D4 | 0 | 0 | 0 | 0 | 0 |
| EXOC7 | Q9UPT5-1 | 0 | 0 | 83165.07 | 126598.336 | 107381.86 |
| EXOC8 | Q8IYI6 | 0 | 0 | 0 | 0 | 107430.6 |
| EXOG | Q9Y2C4-3 | 0 | 0 | 0 | 0 | 0 |

| Gene | ID | s1_16 | s2_21 | s2_22 | s2_23 | s3_31 |
|---|---|---|---|---|---|---|
| EXOSC1 | Q9Y3B2 | 0 | 0 | 0 | 0 | 0 |
| EXOSC10 | Q01780 | 27304.09 | 0 | 72535.12 | 83897.61 | 0 |
| EXOSC2 | Q13868 | 280228.06 | 141359.44 | 134717.48 | 190339.9 | 57630.477 |
| EXOSC2 | Q13868-2 | 82347.18 | 0 | 0 | 0 | 0 |
| EXOSC3 | Q9NQT5 | 153502.5 | 0 | 94242.08 | 0 | 0 |
| EXOSC4 | Q9NPD3 | 145832.55 | 127955.57 | 157252.97 | 0 | 0 |
| EXOSC5 | Q9NQT4 | 243243.03 | 0 | 99233.84 | 0 | 0 |
| EXOSC6 | Q5RKV6 | 0 | 0 | 49265.617 | 0 | 0 |
| EXOSC7 | Q15024 | 0 | 0 | 81809.72 | 0 | 0 |
| EXOSC8 | Q96B26 | 161530.98 | 0 | 120103.836 | 0 | 0 |
| EXOSC9 | Q06265-2 | 99802.93 | 0 | 109754.36 | 0 | 0 |
| EXPH5 | Q8NEV8-2 | 0 | 0 | 0 | 0 | 578066 |
| EXT1 | Q16394 | 0 | 0 | 0 | 0 | 0 |
| EXT2 | Q93063-2 | 0 | 0 | 0 | 0 | 0 |
| EXTL2 | Q9UBQ6 | 0 | 0 | 0 | 0 | 0 |
| EYA3 | Q99504-5 | 0 | 0 | 0 | 0 | 0 |
| EYA3 | Q99504-2 | 0 | 0 | 0 | 0 | 0 |
| EYA4 | O95677-2 | 0 | 0 | 0 | 0 | 0 |
| EZH2 | Q15910-2 | 0 | 0 | 0 | 0 | 0 |
| EZR | P15311 | 1040071.487 | 308125.22 | 1008031.487 | 979756.945 | 807677.9 |
| F10 | P00742 | 0 | 0 | 0 | 0 | 0 |
| F13A1 | P00488 | 0 | 328119.48 | 512192.299 | 623520.626 | 820103.947 |
| F2 | P00734 | 0 | 227161.02 | 314965.8 | 234234.56 | 0 |
| F8A1 | P23610 | 0 | 0 | 0 | 0 | 0 |
| FABP1 | P07148 | 0 | 0 | 0 | 0 | 31146.777 |
| FABP3 | P05413 | 0 | 258757.14 | 347480.44 | 324424.94 | 150901.56 |
| FABP4 | P15090 | 212789.89 | 0 | 99570.664 | 231767.03 | 348414.34 |
| FABP5 | Q01469 | 850690.7 | 2687965 | 906135.9 | 547553.7 | 231018.78 |
| FABP7 | O15540 | 0 | 125802.625 | 157751.81 | 189100.77 | 0 |
| FADD | Q13158 | 0 | 0 | 0 | 0 | 0 |
| FAF1 | Q9UNN5 | 0 | 0 | 63428.996 | 0 | 0 |
| FAF2 | Q96CS3 | 0 | 26735.824 | 47696.734 | 0 | 0 |
| FAH | P16930 | 309222.97 | 0 | 196981.6 | 400643.88 | 279371.72 |
| FAHD1 | Q6P587 | 991754.3 | 157292.94 | 474400.25 | 816921.25 | 455695.25 |
| FAHD1 | Q6P587-2 | 0 | 0 | 0 | 0 | 0 |
| FAHD2A | Q96GK7 | 175558.89 | 0 | 93919.63 | 128797.45 | 81166.58 |
| FAHD2B | Q6P2I3 | 179290.7 | 0 | 95069.09 | 129174.414 | 81451.516 |
| FAM107B | Q9H098 | 0 | 0 | 0 | 0 | 0 |
| FAM114A1 | Q8IWE2 | 204810.62 | 79983.15 | 378072.72 | 287463.47 | 251939.03 |
| FAM114A1 | Q8IWE2-2 | 0 | 0 | 0 | 34687.33 | 0 |
| FAM114A2 | Q9NRY5 | 178731.03 | 0 | 107819.31 | 147196.38 | 122397.37 |
| FAM118B | Q9BPY3 | 0 | 0 | 0 | 0 | 0 |
| FAM120A | Q9NZB2-4 | 0 | 0 | 0 | 11804.634 | 0 |

| Gene | ID | s1_16 | s2_21 | s2_22 | s2_23 | s3_31 |
| --- | --- | --- | --- | --- | --- | --- |
| FAM120C | Q9NX05 | 0 | 0 | 0 | 0 | 0 |
| FAM126A | Q9BYI3-3 | 0 | 0 | 0 | 0 | 0 |
| FAM160B1 | Q5W0V3-2 | 0 | 0 | 0 | 0 | 0 |
| FAM162A | Q96A26 | 0 | 0 | 0 | 0 | 0 |
| FAM168A | Q92567-2 | 0 | 0 | 0 | 0 | 0 |
| FAM168B | A1KXE4-2 | 0 | 0 | 0 | 0 | 0 |
| FAM169A | Q9Y6X4 | 0 | 0 | 46657.547 | 0 | 0 |
| FAM171A1 | Q5VUB5 | 0 | 0 | 0 | 0 | 0 |
| FAM171A2 | A8MVW0 | 0 | 0 | 0 | 0 | 0 |
| FAM172A | Q8WUF8-2 | 0 | 0 | 0 | 0 | 0 |
| FAM177A1 | Q8N128-2 | 0 | 0 | 0 | 0 | 0 |
| FAM180B | Q6P0A1 | 0 | 0 | 0 | 0 | 0 |
| FAM186B | Q8IYM0-2 | 0 | 0 | 0 | 0 | 0 |
| FAM20B | O75063 | 0 | 0 | 0 | 0 | 0 |
| FAM210A | Q96ND0 | 0 | 0 | 0 | 0 | 0 |
| FAM234A | Q9H0X4-2 | 0 | 0 | 0 | 0 | 0 |
| FAM3C | Q92520 | 335286.97 | 136407.58 | 579785.92 | 588104.14 | 351659.05 |
| FAM50A | Q14320 | 0 | 0 | 0 | 0 | 0 |
| FAM8A1 | Q9UBU6 | 0 | 0 | 0 | 0 | 0 |
| FAM91A1 | Q658Y4 | 0 | 0 | 0 | 0 | 0 |
| FAM98A | Q8NCA5 | 58277.41 | 0 | 121643.62 | 277267.9 | 0 |
| FAM98B | Q52LJ0-1 | 0 | 313527.3 | 124012.62 | 131322.72 | 147098.88 |
| FAM98B | Q52LJ0 | 129648.69 | 0 | 0 | 0 | 0 |
| FAP | Q12884 | 0 | 0 | 87952.125 | 145193.33 | 0 |
| FAP | Q12884-2 | 0 | 0 | 0 | 0 | 0 |
| FARP1 | Q9Y4F1 | 174747.477 | 377326.685 | 201941.27 | 154152.56 | 0 |
| FARP1 | Q9Y4F1-2 | 0 | 0 | 0 | 0 | 0 |
| FARSA | Q9Y285 | 235245.62 | 162667.67 | 138553.27 | 227230.16 | 170046 |
| FARSA | Q9Y285-2 | 29904.396 | 0 | 0 | 0 | 0 |
| FARSB | Q9NSD9 | 254858.088 | 103296.26 | 338010.97 | 285739.94 | 155982.78 |
| FASN | P49327 | 431600.06 | 330447.255 | 493013.37 | 502401.18 | 398992.608 |
| FAT3 | Q8TDW7-1 | 0 | 0 | 0 | 0 | 0 |
| FAT4 | Q6V0I7 | 0 | 0 | 66982.4 | 0 | 0 |
| FAT4 | Q6V0I7-3 | 0 | 23830.379 | 0 | 24567.785 | 0 |
| FAU | P62861 | 0 | 0 | 0 | 0 | 0 |
| FBF1 | Q8TES7-2 | 0 | 0 | 0 | 0 | 0 |
| FBL | P22087 | 584218.005 | 721492.095 | 681359.11 | 359150.28 | 293350.3 |
| FBLIM1 | Q8WUP2-3 | 0 | 0 | 0 | 0 | 0 |
| FBLN1 | P23142 | 866865.94 | 1151384.154 | 919409.82 | 1109600.415 | 483518.466 |
| FBLN1 | P23142-4 | 978160.48 | 648436.1 | 935624.575 | 1057592.494 | 542979.15 |
| FBLN2 | P98095-2 | 62714.15 | 308100.75 | 662709.25 | 677279.428 | 253510.123 |
| FBLN5 | Q9UBX5 | 122099.04 | 509586.146 | 419009.74 | 145091.55 | 85844.21 |
| FBLN7 | Q53RD9-2 | 0 | 0 | 0 | 0 | 0 |

| Gene | ID | s1_16 | s2_21 | s2_22 | s2_23 | s3_31 |
|---|---|---|---|---|---|---|
| FBLN7 | Q53RD9-3 | 0 | 0 | 44355.082 | 0 | 0 |
| FBN1 | P35555 | 29463.678 | 256429.934 | 430083.456 | 306276.92 | 337803.302 |
| FBN2 | P35556 | 364084.286 | 670966.645 | 553086.81 | 520501.13 | 202496.45 |
| FBN3 | Q75N90 | 0 | 137304.69 | 228775 | 96849.21 | 42396.8 |
| FBP1 | P09467 | 0 | 0 | 0 | 0 | 0 |
| FBP2 | O00757 | 0 | 0 | 0 | 0 | 113704.37 |
| FBXL12 | Q9NXK8-2 | 0 | 0 | 0 | 0 | 0 |
| FBXL18 | Q96ME1-4 | 0 | 0 | 0 | 0 | 0 |
| FBXO22 | Q8NEZ5 | 0 | 0 | 136721.77 | 77801.83 | 0 |
| FBXO22 | Q8NEZ5-2 | 0 | 0 | 0 | 0 | 0 |
| FBXW12 | Q6X9E4-2 | 0 | 0 | 0 | 0 | 0 |
| FBXW8 | Q8N3Y1-2 | 0 | 0 | 0 | 0 | 0 |
| FCGBP | Q9Y6R7 | 0 | 0 | 0 | 0 | 0 |
| FCGRT | P55899 | 0 | 0 | 79322.96 | 143785.73 | 127083.87 |
| FCHSD1 | Q86WN1-3 | 0 | 0 | 0 | 0 | 0 |
| FCN1 | O00602 | 0 | 0 | 0 | 0 | 0 |
| FDFT1 | P37268-5 | 0 | 0 | 0 | 0 | 0 |
| FDPS | P14324-2 | 110124.625 | 770719.94 | 530892.3 | 0 | 0 |
| FDX1 | P10109 | 0 | 0 | 0 | 0 | 0 |
| FDX2 | Q6P4F2 | 0 | 0 | 0 | 0 | 0 |
| FECH | P22830-2 | 0 | 146064.72 | 126258.914 | 0 | 0 |
| FEN1 | P39748 | 521738.853 | 381209.06 | 215675.02 | 172963.14 | 117102.19 |
| FER | P16591-2 | 0 | 0 | 0 | 0 | 0 |
| FERMT2 | Q96AC1-3 | 136630.83 | 227469.42 | 142646.47 | 248220.84 | 194298.78 |
| FERMT2 | Q96AC1-2 | 0 | 0 | 0 | 0 | 0 |
| FERMT3 | Q86UX7-2 | 0 | 0 | 108058.92 | 0 | 0 |
| FGA | P02671-2 | 110630.586 | 619482.14 | 555996 | 1067629.66 | 532220.07 |
| FGA | P02671 | 0 | 81352.25 | 284378.6 | 57046.348 | 180306.02 |
| FGB | P02675 | 204175.06 | 1669364.53 | 1244292.78 | 1421105.986 | 1271968.88 |
| FGF2 | P09038-1 | 0 | 0 | 0 | 0 | 0 |
| FGG | P02679-2 | 93377.46 | 663522.17 | 970245.57 | 915285.56 | 759283.24 |
| FGGY | Q96C11-3 | 0 | 0 | 0 | 0 | 0 |
| FGL2 | Q14314 | 0 | 0 | 0 | 0 | 0 |
| FH | P07954-2 | 961316.77 | 837055.94 | 593853.7 | 543634.94 | 305734.7 |
| FHL1 | Q13642-1 | 826572.04 | 4555402 | 2974494.55 | 1590515.014 | 403769.93 |
| FHL2 | Q14192 | 0 | 0 | 0 | 0 | 0 |
| FHL3 | Q13643 | 38681.367 | 64467.71 | 222692.8 | 178872.75 | 112417.36 |
| FHOD1 | Q9Y613 | 0 | 0 | 0 | 0 | 0 |
| FIBIN | Q8TAL6 | 0 | 0 | 0 | 0 | 0 |
| FIBP | O43427-2 | 0 | 0 | 66804.805 | 0 | 0 |
| FILIP1 | Q7Z7B0-2 | 0 | 0 | 0 | 0 | 51482.69 |
| FIP1L1 | Q6UN15-3 | 345774.034 | 365676.8 | 362821.97 | 181756.34 | 0 |
| FIP1L1 | Q6UN15-5 | 119443.19 | 94164.71 | 0 | 0 | 0 |

| Gene | ID | s1_16 | s2_21 | s2_22 | s2_23 | s3_31 |
|---|---|---|---|---|---|---|
| FIS1 | Q9Y3D6 | 0 | 0 | 0 | 0 | 0 |
| FITM1 | A5D6W6 | 0 | 0 | 0 | 0 | 0 |
| FITM2 | Q8N6M3 | 0 | 0 | 0 | 0 | 0 |
| FKBP10 | Q96AY3 | 1203544.09 | 1167931.5 | 1547336.523 | 816599.1 | 424027.06 |
| FKBP11 | Q9NYL4-2 | 0 | 0 | 0 | 0 | 44715.727 |
| FKBP14 | Q9NWM8 | 0 | 0 | 0 | 0 | 0 |
| FKBP15 | Q5T1M5-2 | 0 | 0 | 0 | 0 | 0 |
| FKBP15 | Q5T1M5 | 22297.83 | 0 | 0 | 61874.742 | 0 |
| FKBP1A | P62942 | 143036.98 | 901677.1 | 225607.67 | 159722.86 | 0 |
| FKBP2 | P26885 | 179217.12 | 0 | 189325.92 | 308103.78 | 359282.75 |
| FKBP3 | Q00688 | 168270.14 | 988558.2 | 499310.97 | 146095.2 | 0 |
| FKBP4 | Q02790 | 800182.31 | 1336511.8 | 692651.75 | 563240.2 | 593914.3 |
| FKBP5 | Q13451 | 417425.5 | 0 | 290648.53 | 525745.5 | 388751.66 |
| FKBP7 | Q9Y680-3 | 243076.36 | 233020.3 | 439538.78 | 168891.95 | 89251.195 |
| FKBP8 | Q14318-2 | 284136.544 | 57293.477 | 31877.82 | 70694.72 | 64892.06 |
| FKBP9 | O95302 | 612339.84 | 654254.94 | 656173.9 | 799630.383 | 613232.9 |
| FKBP9 | O95302-3 | 0 | 0 | 0 | 0 | 0 |
| FLAD1 | Q8NFF5-2 | 0 | 0 | 0 | 0 | 0 |
| FLCN | Q8NFG4 | 0 | 0 | 0 | 0 | 0 |
| FLG | P20930 | 0 | 0 | 0 | 0 | 0 |
| FLG2 | Q5D862 | 0 | 0 | 0 | 0 | 0 |
| FLI1 | Q01543-2 | 138576.77 | 0 | 33104.812 | 0 | 0 |
| FLII | Q13045-2 | 0 | 0 | 137421.12 | 171142.23 | 138162.88 |
| FLII | Q13045-3 | 0 | 0 | 0 | 0 | 0 |
| FLNA | P21333-2 | 1502400.274 | 1631186.098 | 2010633.116 | 1472145.42 | 1214585.4 |
| FLNB | O75369-2 | 1133836.768 | 1676472.9 | 1773751.985 | 1339385.48 | 717472.975 |
| FLNB | O75369-8 | 268651.47 | 254637.33 | 195327.69 | 340147.6 | 249230.77 |
| FLNC | Q14315 | 924092.66 | 2471910.44 | 2536848.27 | 2650690.28 | 2104077.9 |
| FLNC | Q14315-2 | 577375.66 | 1167441.76 | 1112941.76 | 1317088.99 | 1425148.4 |
| FLOT1 | O75955 | 0 | 31367.158 | 172147.441 | 70253.057 | 166107.057 |
| FLOT2 | Q14254 | 0 | 50516.473 | 56300.49 | 53042.188 | 56098.332 |
| FLRT2 | O43155 | 0 | 0 | 82405.076 | 25109.717 | 0 |
| FLVCR1 | Q9Y5Y0-2 | 0 | 0 | 0 | 0 | 0 |
| FLVCR2 | Q9UPI3 | 0 | 0 | 0 | 28977.13 | 34750.742 |
| FMNL2 | Q96PY5-3 | 0 | 0 | 0 | 0 | 0 |
| FMNL3 | Q8IVF7-2 | 0 | 0 | 116946.875 | 0 | 0 |
| FMOD | Q06828 | 138822.5 | 438220.49 | 731790.8 | 1323349.1 | 627715.14 |
| FMR1 | Q06787-3 | 110623.95 | 0 | 67031.445 | 123783.875 | 73626.055 |
| FMR1 | Q06787-2 | 160838.97 | 0 | 0 | 64633.09 | 56094.414 |
| FN1 | P02751-1 | 1072503.4 | 1165184.44 | 1398271.32 | 1465987.51 | 1323697.23 |
| FN1 | P02751 | 413737.94 | 528911.25 | 340816.5 | 593617.06 | 552108 |
| FN1 | P02751-10 | 410013.25 | 523977.62 | 338315.34 | 593552 | 548274.7 |
| FN3K | Q9H479 | 0 | 0 | 0 | 0 | 0 |

| Gene | ID | s1_16 | s2_21 | s2_22 | s2_23 | s3_31 |
| --- | --- | --- | --- | --- | --- | --- |
| FN3KRP | Q9HA64 | 100476.97 | 0 | 113681.17 | 0 | 0 |
| FNBP1 | Q96RU3-2 | 0 | 0 | 0 | 0 | 0 |
| FNBP1L | Q5T0N5-2 | 0 | 0 | 137939.38 | 0 | 0 |
| FNBP4 | Q8N3X1-2 | 0 | 0 | 0 | 0 | 0 |
| FNDC1 | Q4ZHG4 | 0 | 0 | 300799.94 | 772707.25 | 774415.22 |
| FNDC1 | Q4ZHG4-2 | 0 | 0 | 0 | 0 | 94571.83 |
| FNDC3A | Q9Y2H6-2 | 0 | 41811.977 | 42600.926 | 36014.97 | 31023.158 |
| FNDC3B | Q53EP0 | 0 | 50365.51 | 70576.38 | 41067.2 | 31770.355 |
| FNTA | P49354 | 78380.734 | 0 | 57529.805 | 105448.37 | 81776.68 |
| FNTB | P49356 | 0 | 0 | 77126.07 | 0 | 0 |
| FNTB | P49356-2 | 0 | 0 | 0 | 0 | 0 |
| FOCAD | Q5VW36 | 0 | 0 | 0 | 0 | 0 |
| FOXC1 | Q12948 | 57705.043 | 0 | 0 | 0 | 0 |
| FOXK1 | P85037 | 0 | 0 | 79586.08 | 0 | 91021.14 |
| FOXK1 | P85037-2 | 0 | 0 | 0 | 0 | 0 |
| FOXM1 | Q08050-2 | 0 | 0 | 0 | 0 | 0 |
| FOXO3 | O43524-2 | 0 | 0 | 0 | 0 | 0 |
| FOXP1 | Q9H334-4 | 0 | 0 | 0 | 0 | 0 |
| FOXP2 | O15409-4 | 0 | 0 | 0 | 0 | 0 |
| FOXP4 | Q8IVH2-2 | 0 | 0 | 0 | 0 | 0 |
| FRAS1 | Q86XX4-2 | 0 | 35323.625 | 41846.24 | 0 | 25537.062 |
| FREM1 | Q5H8C1 | 0 | 0 | 0 | 0 | 0 |
| FREM2 | Q5SZK8-2 | 0 | 0 | 0 | 0 | 0 |
| FREM2 | Q5SZK8 | 0 | 58135.14 | 52989.17 | 32172.523 | 48231.32 |
| FRG1 | Q14331 | 0 | 0 | 0 | 0 | 0 |
| FRMD3 | A2A2Y4-2 | 0 | 0 | 0 | 0 | 0 |
| FRMD4A | Q9P2Q2 | 0 | 0 | 0 | 0 | 0 |
| FRY | Q5TBA9 | 0 | 0 | 0 | 0 | 0 |
| FRYL | O94915 | 0 | 0 | 0 | 0 | 0 |
| FRZB | Q92765 | 0 | 0 | 0 | 0 | 0 |
| FSCN1 | Q16658 | 4473035.9 | 977488.72 | 3388642.53 | 3947554.16 | 3085986.495 |
| FSCN2 | O14926-2 | 0 | 0 | 0 | 0 | 0 |
| FSD1 | Q9BTV5 | 0 | 0 | 0 | 0 | 0 |
| FSD1L | Q9BXM9-2 | 0 | 0 | 0 | 0 | 0 |
| FSD2 | A1L4K1-2 | 0 | 0 | 0 | 0 | 0 |
| FSTL1 | Q12841-2 | 0 | 0 | 0 | 0 | 0 |
| FTH1 | P02794 | 397877.523 | 353682.8 | 560817 | 266752.22 | 0 |
| FTL | P02792 | 455062.52 | 687684.4 | 1400726.6 | 593145.5 | 338440.62 |
| FTO | Q9C0B1 | 262386.12 | 419779.03 | 141367.88 | 208873.7 | 150124.69 |
| FTSJ3 | Q8IY81 | 37792.56 | 0 | 50436.066 | 95374.4 | 0 |
| FUBP1 | Q96AE4 | 1403724.6 | 774003.4 | 853632.2 | 566426.94 | 231910.315 |
| FUBP1 | Q96AE4-2 | 1441107.23 | 754121.1 | 820150.06 | 580707.56 | 231910.315 |
| FUBP3 | Q96I24 | 303386.93 | 496286.94 | 559759.019 | 546903.845 | 86778.04 |

| Gene | ID | s1_16 | s2_21 | s2_22 | s2_23 | s3_31 |
|---|---|---|---|---|---|---|
| FUCA1 | P04066 | 0 | 0 | 0 | 0 | 0 |
| FUCA2 | Q9BTY2-2 | 0 | 0 | 0 | 0 | 0 |
| FUNDC2 | Q9BWH2 | 0 | 0 | 0 | 0 | 0 |
| FUS | P35637-2 | 1869576.387 | 3178437.13 | 1519316.04 | 576216.53 | 382040.44 |
| FUT11 | Q495W5-2 | 0 | 0 | 81237.3 | 110925.84 | 78253.99 |
| FXN | Q16595 | 0 | 0 | 0 | 0 | 0 |
| FXR1 | P51114 | 177458.52 | 300434.58 | 179905.33 | 251883.904 | 167416.685 |
| FXR1 | P51114-2 | 0 | 0 | 0 | 0 | 0 |
| FXR2 | P51116 | 146620.48 | 0 | 88721.15 | 0 | 0 |
| FYCO1 | Q9BQS8-4 | 0 | 0 | 117945.695 | 0 | 0 |
| FYN | P06241 | 0 | 316633.1 | 391348.94 | 60687.527 | 0 |
| FYTTD1 | Q96QD9-2 | 0 | 0 | 0 | 0 | 0 |
| FYTTD1 | Q96QD9 | 73659.47 | 0 | 0 | 0 | 92723.12 |
| FZD2 | Q14332 | 0 | 0 | 0 | 0 | 0 |
| G3BP1 | Q13283 | 911873.73 | 385881.25 | 1003635.44 | 687725.686 | 413793.44 |
| G3BP2 | Q9UN86 | 207231.53 | 702671.06 | 405284.5 | 309024.8 | 234045.44 |
| G3BP2 | Q9UN86-2 | 66993.664 | 0 | 0 | 0 | 0 |
| G6PC3 | Q9BUM1 | 0 | 53496.14 | 67365.195 | 43932.11 | 39541.36 |
| G6PD | P11413-2 | 604028 | 163639.39 | 196499.64 | 247002.34 | 183070.2 |
| GAA | P10253 | 255379.69 | 0 | 186078.39 | 241179.53 | 259467.03 |
| GAB1 | Q13480-2 | 0 | 0 | 121893.51 | 0 | 0 |
| GABARAPL2 | P60520 | 0 | 0 | 0 | 0 | 0 |
| GABPA | Q06546 | 245556.92 | 0 | 81451.69 | 158558.06 | 0 |
| GABPB1 | Q06547-2 | 0 | 0 | 0 | 0 | 0 |
| GADD45GIP1 | Q8TAE8 | 0 | 0 | 0 | 0 | 0 |
| GAK | O14976-2 | 0 | 0 | 0 | 0 | 0 |
| GALC | P54803 | 0 | 0 | 60808.367 | 0 | 47591.203 |
| GALC | P54803-4 | 0 | 0 | 0 | 0 | 0 |
| GALE | Q14376 | 0 | 0 | 251430.05 | 183229.33 | 100161.83 |
| GALK1 | P51570-2 | 208946.06 | 291671.03 | 244810.66 | 196335.8 | 0 |
| GALM | Q96C23 | 202495.34 | 134883.88 | 136101.61 | 177469.42 | 124102.734 |
| GALNS | P34059 | 0 | 0 | 128178.04 | 0 | 79516.82 |
| GALNT1 | Q10472 | 0 | 0 | 39095.168 | 0 | 0 |
| GALNT2 | Q10471-2 | 0 | 0 | 112527.82 | 0 | 99659.375 |
| GALNT2 | Q10471 | 0 | 61951.66 | 91574.41 | 66002.42 | 59398.45 |
| GALT | P07902 | 0 | 0 | 0 | 0 | 0 |
| GAMT | Q14353 | 0 | 0 | 126605.46 | 195058.05 | 339862.25 |
| GANAB | Q14697 | 1276146.165 | 1200079.734 | 1830334.1 | 1175475.267 | 701621.29 |
| GANAB | Q14697-2 | 1264214.084 | 1116616.6 | 1827343.1 | 1125718.9 | 642296.56 |
| GAP43 | P17677-2 | 0 | 791858.06 | 911492.06 | 118515.23 | 0 |
| GAPDH | P04406 | 26728407.63 | 39898900.41 | 61249257.14 | 25040975.7 | 6951635.45 |
| GAPDHS | O14556 | 0 | 4359236 | 0 | 0 | 0 |
| GAPVD1 | Q14C86-2 | 0 | 0 | 51317.938 | 0 | 0 |

| Gene | ID | s1_16 | s2_21 | s2_22 | s2_23 | s3_31 |
|---|---|---|---|---|---|---|
| GAR1 | Q9NY12-2 | 124580.625 | 0 | 0 | 0 | 0 |
| GARS1 | P41250 | 547505.027 | 398076.3 | 592172.7 | 687006.5 | 472927.1 |
| GART | P22102 | 538208.146 | 207859.95 | 303080.3 | 488105.75 | 359341.78 |
| GAS1 | P54826 | 0 | 0 | 0 | 0 | 0 |
| GAS2 | O43903 | 1818582.6 | 758696.83 | 1645990.9 | 773268.9 | 0 |
| GAS2L3 | Q86XJ1 | 0 | 0 | 0 | 0 | 0 |
| GATAD1 | Q8WUU5 | 0 | 0 | 0 | 0 | 0 |
| GATAD2A | Q86YP4-2 | 95466.71 | 0 | 86184.66 | 0 | 0 |
| GATAD2B | Q8WXI9 | 122272.97 | 157687.53 | 93187.37 | 0 | 0 |
| GATD1 | Q8NB37 | 0 | 0 | 144239.95 | 0 | 0 |
| GATD1 | Q8NB37-2 | 0 | 0 | 0 | 0 | 0 |
| GATD3B | A0A0B4J2D5 | 412888.97 | 225639.11 | 328600.22 | 374362.06 | 201106.52 |
| GATD3B | A0A0B4J2D5-2 | 0 | 0 | 0 | 0 | 0 |
| GATM | P50440-2 | 0 | 0 | 269079.94 | 450126.84 | 427968.8 |
| GBA | P04062-2 | 0 | 0 | 0 | 0 | 0 |
| GBE1 | Q04446 | 0 | 0 | 93643.4 | 135228.39 | 0 |
| GBF1 | Q92538-2 | 0 | 39693.152 | 116819.8 | 119636.62 | 141668.84 |
| GBP1 | P32455 | 0 | 0 | 0 | 0 | 0 |
| GBP3 | Q9H0R5-4 | 0 | 0 | 0 | 0 | 0 |
| GC | P02774-3 | 0 | 0 | 113531.82 | 580365.06 | 166858.88 |
| GCA | P28676 | 0 | 0 | 0 | 0 | 0 |
| GCDH | Q92947 | 0 | 0 | 148992.53 | 0 | 0 |
| GCHFR | P30047-2 | 161764.73 | 0 | 60669.918 | 0 | 0 |
| GCLC | P48506 | 0 | 0 | 0 | 0 | 0 |
| GCLM | P48507-2 | 0 | 0 | 0 | 0 | 0 |
| GCN1 | Q92616 | 100261.27 | 39566.973 | 135249.3 | 181414.284 | 124682.99 |
| GCSH | P23434 | 0 | 212015.88 | 244776.28 | 288179.94 | 0 |
| GDF5 | P43026 | 0 | 0 | 0 | 0 | 0 |
| GDI1 | P31150 | 1412329.324 | 461406.8 | 1295067.4 | 1364165.73 | 1161817.6 |
| GDI2 | P50395 | 2273449.24 | 838462.48 | 1812866.6 | 1542857.9 | 1002279.5 |
| GDPD1 | Q8N9F7-2 | 0 | 0 | 0 | 0 | 0 |
| GEMIN4 | P57678 | 0 | 21803.654 | 29163.016 | 0 | 0 |
| GEMIN5 | Q8TEQ6 | 0 | 0 | 0 | 0 | 0 |
| GET3 | O43681 | 925253.44 | 536007.7 | 471762.44 | 438177.66 | 377399.12 |
| GET4 | Q7L5D6 | 173568.77 | 0 | 87492.24 | 152353.75 | 135808.39 |
| GET4 | Q7L5D6-2 | 0 | 0 | 0 | 0 | 0 |
| GFM1 | Q96RP9-2 | 0 | 0 | 63483.16 | 0 | 0 |
| GFM2 | Q969S9-2 | 0 | 0 | 0 | 0 | 0 |
| GFPT1 | Q06210-2 | 489288.38 | 288382.97 | 408038.03 | 502169.66 | 324916.75 |
| GFPT2 | O94808 | 138233.55 | 257625.89 | 78306.54 | 147071.66 | 96616.336 |
| GFRA1 | P56159-2 | 0 | 0 | 0 | 0 | 0 |
| GGA1 | Q9UJY5-3 | 0 | 0 | 51149.973 | 0 | 0 |
| GGA1 | Q9UJY5-2 | 0 | 0 | 0 | 0 | 0 |

| Gene | ID | s1_16 | s2_21 | s2_22 | s2_23 | s3_31 |
|---|---|---|---|---|---|---|
| GGA2 | Q9UJY4 | 0 | 0 | 0 | 0 | 0 |
| GGACT | Q9BVM4 | 0 | 0 | 0 | 0 | 0 |
| GGCT | O75223 | 76179.22 | 299840.2 | 707510.1 | 0 | 0 |
| GGCX | P38435-2 | 0 | 0 | 0 | 0 | 0 |
| GGH | Q92820 | 490823.613 | 169603.34 | 397697.9 | 348469.72 | 147941.02 |
| GGT5 | P36269-2 | 0 | 0 | 0 | 0 | 0 |
| GHITM | Q9H3K2 | 0 | 0 | 0 | 0 | 0 |
| GID8 | Q9NWU2 | 169770.64 | 0 | 59519.73 | 0 | 0 |
| GIGYF2 | Q6Y7W6-3 | 0 | 0 | 0 | 0 | 0 |
| GIGYF2 | Q6Y7W6-4 | 16586.299 | 0 | 0 | 0 | 0 |
| GIMAP4 | Q9NUV9 | 0 | 0 | 94435.58 | 0 | 82183.08 |
| GINS1 | Q14691 | 0 | 0 | 0 | 0 | 0 |
| GINS2 | Q9Y248 | 0 | 0 | 0 | 0 | 0 |
| GINS3 | Q9BRX5-3 | 0 | 0 | 0 | 0 | 0 |
| GINS4 | Q9BRT9 | 0 | 0 | 0 | 0 | 0 |
| GIPC1 | O14908-2 | 0 | 0 | 0 | 0 | 0 |
| GIT1 | Q9Y2X7-3 | 73705.4 | 0 | 0 | 127778.26 | 115234.124 |
| GIT2 | Q14161-5 | 0 | 0 | 133245 | 135762.12 | 132339.92 |
| GIT2 | Q14161-3 | 59963.797 | 71532.97 | 0 | 52061.453 | 57107.746 |
| GLA | P06280 | 0 | 0 | 0 | 0 | 0 |
| GLB1 | P16278-3 | 281310.34 | 312600.4 | 1190518.6 | 298566.34 | 0 |
| GLB1 | P16278-2 | 0 | 0 | 0 | 0 | 0 |
| GLCE | O94923 | 0 | 0 | 0 | 0 | 0 |
| GLE1 | Q53GS7-2 | 0 | 0 | 0 | 0 | 0 |
| GLG1 | Q92896-2 | 474526.473 | 220331.453 | 666067.29 | 702005.545 | 371232.03 |
| GLI3 | P10071 | 0 | 0 | 0 | 0 | 0 |
| GLIPR2 | Q9H4G4 | 0 | 294562.94 | 829056.8 | 548081.7 | 546738.9 |
| GLMN | Q92990 | 0 | 0 | 0 | 0 | 0 |
| GLO1 | Q04760 | 838993.44 | 437700.75 | 558103.1 | 562183.94 | 359899.72 |
| GLO1 | Q04760-2 | 131339.56 | 0 | 0 | 0 | 0 |
| GLOD4 | Q9HC38-2 | 433523.54 | 538630.3 | 269330.4 | 264435.12 | 239423.34 |
| GLRB | P48167-2 | 0 | 0 | 0 | 0 | 0 |
| GLRX | P35754 | 0 | 0 | 0 | 109482.18 | 0 |
| GLRX3 | O76003 | 312124.34 | 110748.42 | 103073.555 | 219413.89 | 224624.2 |
| GLRX5 | Q86SX6 | 0 | 0 | 73626.66 | 0 | 0 |
| GLS | O94925-3 | 165462.92 | 131436.27 | 116341.8 | 107719.51 | 79697.15 |
| GLT8D1 | Q68CQ7-2 | 0 | 25778.635 | 31895.436 | 0 | 0 |
| GLT8D2 | Q9H1C3 | 0 | 37712.863 | 80445.641 | 29287.652 | 0 |
| GLTP | Q9NZD2 | 0 | 0 | 0 | 0 | 0 |
| GLUD1 | P00367 | 382849.47 | 288950.12 | 245422.44 | 299560.44 | 180557.22 |
| GLUD1 | P00367-3 | 199956.11 | 0 | 0 | 36811.465 | 0 |
| GLUL | P15104 | 0 | 0 | 65398.504 | 0 | 0 |
| GLYR1 | Q49A26-2 | 74555.85 | 0 | 153103.39 | 110291.91 | 67756.586 |

| Gene | ID | s1_16 | s2_21 | s2_22 | s2_23 | s3_31 |
|---|---|---|---|---|---|---|
| GM2A | P17900 | 0 | 0 | 0 | 0 | 0 |
| GMDS | O60547-2 | 400743.53 | 0 | 242186.19 | 284340 | 159178.31 |
| GMEB1 | Q9Y692-2 | 0 | 0 | 0 | 0 | 0 |
| GMEB2 | Q9UKD1 | 0 | 0 | 0 | 0 | 0 |
| GMFB | P60983 | 845628.56 | 597769.75 | 514497.34 | 904651.7 | 673118.25 |
| GMFG | O60234 | 0 | 0 | 93685.02 | 0 | 0 |
| GMPPA | Q96IJ6-2 | 0 | 0 | 0 | 0 | 0 |
| GMPPB | Q9Y5P6-2 | 121118.695 | 0 | 233524.89 | 132649.75 | 0 |
| GMPR | P36959 | 0 | 0 | 0 | 0 | 68508.14 |
| GMPR2 | Q9P2T1-2 | 0 | 0 | 0 | 0 | 0 |
| GMPS | P49915 | 702739.6 | 683036.5 | 331939.34 | 413666.06 | 250704.1 |
| GMPS | P49915-2 | 28979.305 | 0 | 0 | 0 | 0 |
| GNA11 | P29992 | 0 | 277109.4 | 154034 | 151295.6 | 154338.05 |
| GNA13 | Q14344 | 0 | 469351.22 | 208291.67 | 161422.36 | 239263.3 |
| GNA14 | O95837 | 0 | 0 | 0 | 0 | 0 |
| GNAI1 | P63096 | 340076.22 | 314280.3 | 795510.3 | 435692.9 | 301607 |
| GNAI2 | P04899 | 635543.408 | 361645.08 | 911428.706 | 839753.28 | 527026.03 |
| GNAI2 | P04899-4 | 684723.4 | 411170.38 | 869495 | 855026.44 | 480515.16 |
| GNAI3 | P08754 | 473614.75 | 438789.4 | 615663.843 | 503929.56 | 438178.7 |
| GNAO1 | P09471-2 | 286265.75 | 932510.06 | 694609.44 | 347426.06 | 72647.51 |
| GNAQ | P50148 | 0 | 252579.06 | 136671.44 | 121096.93 | 0 |
| GNAS | Q5JWF2 | 261514.97 | 439068.2 | 312653.84 | 160635.84 | 176672.89 |
| GNAS | Q5JWF2-2 | 0 | 0 | 0 | 0 | 0 |
| GNAS | P63092-2 | 0 | 0 | 0 | 0 | 0 |
| GNB1 | P62873 | 1024676.22 | 281948.617 | 1042684.15 | 898183.78 | 473607.01 |
| GNB2 | P62879 | 1006943.88 | 206991.206 | 882001.095 | 1377274.58 | 1006110.88 |
| GNB4 | Q9HAV0 | 0 | 338482.84 | 495514.1 | 324697.03 | 357205.425 |
| GNE | Q9Y223-2 | 0 | 0 | 0 | 0 | 0 |
| GNG12 | Q9UBI6 | 0 | 0 | 0 | 0 | 0 |
| GNG2 | P59768 | 0 | 0 | 0 | 0 | 0 |
| GNL1 | P36915 | 0 | 0 | 950127.4 | 88741.63 | 55947.18 |
| GNL1 | P36915-2 | 0 | 0 | 0 | 0 | 0 |
| GNL2 | Q13823 | 0 | 0 | 0 | 0 | 0 |
| GNL3 | Q9BVP2-2 | 52090.945 | 0 | 88329.18 | 125271.47 | 98722.65 |
| GNPAT | O15228-2 | 0 | 0 | 0 | 0 | 0 |
| GNPDA1 | P46926 | 530620.7 | 367240.84 | 378316.88 | 341190.6 | 208676.5 |
| GNPDA1 | P46926-2 | 0 | 0 | 0 | 0 | 0 |
| GNPDA2 | Q8TDQ7-3 | 203919.27 | 303323.88 | 217560.03 | 177598.11 | 88822.625 |
| GNPNAT1 | Q96EK6 | 0 | 0 | 97501.31 | 0 | 0 |
| GNS | P15586 | 0 | 238061.19 | 285303.4 | 0 | 0 |
| GOLGA2 | Q08379-2 | 0 | 0 | 0 | 0 | 0 |
| GOLGA2 | Q08379 | 61557.924 | 97673.529 | 93837.8 | 127487.06 | 125707.286 |
| GOLGA3 | Q08378-2 | 0 | 0 | 0 | 63346.86 | 59583.83 |

| Gene | ID | s1_16 | s2_21 | s2_22 | s2_23 | s3_31 |
|---|---|---|---|---|---|---|
| GOLGA4 | Q13439-3 | 0 | 0 | 36075.496 | 0 | 0 |
| GOLGA5 | Q8TBA6-2 | 0 | 0 | 0 | 0 | 0 |
| GOLGA7 | Q7Z5G4 | 0 | 0 | 0 | 0 | 0 |
| GOLGB1 | Q14789-2 | 0 | 50360.57 | 50386.426 | 56367.203 | 47918.8 |
| GOLIM4 | O00461 | 0 | 43434.727 | 55448.234 | 44232.688 | 30546.807 |
| GOLM1 | Q8NBJ4-2 | 0 | 0 | 0 | 0 | 0 |
| GOLM2 | Q6P4E1-2 | 0 | 0 | 0 | 0 | 0 |
| GOLPH3 | Q9H4A6 | 0 | 0 | 0 | 0 | 0 |
| GOLT1B | Q9Y3E0 | 323469.47 | 96634.234 | 555319.83 | 326285.19 | 440221.2 |
| GOPC | Q9HD26-2 | 0 | 0 | 0 | 0 | 0 |
| GORAB | Q5T7V8-2 | 0 | 0 | 0 | 0 | 0 |
| GORASP1 | Q9BQQ3-3 | 0 | 0 | 0 | 0 | 0 |
| GORASP2 | Q9H8Y8-3 | 145160.59 | 289738.25 | 249266.27 | 244821.19 | 105835.61 |
| GORASP2 | Q9H8Y8-2 | 0 | 0 | 0 | 39197.754 | 0 |
| GOSR1 | O95249-2 | 0 | 0 | 0 | 0 | 0 |
| GOSR2 | O14653-2 | 0 | 37299.26 | 0 | 22337.998 | 0 |
| GOT1 | P17174 | 906526.822 | 226512.25 | 705253 | 731959.8 | 610173.5 |
| GOT2 | P00505 | 715554.635 | 929405.94 | 978455.44 | 504210.12 | 200960.2 |
| GPAA1 | O43292-2 | 0 | 0 | 0 | 0 | 0 |
| GPAA1 | O43292 | 0 | 0 | 0 | 0 | 0 |
| GPATCH1 | Q9BRR8 | 0 | 0 | 0 | 0 | 0 |
| GPATCH8 | Q9UKJ3-2 | 0 | 0 | 0 | 12086.099 | 0 |
| GPC1 | P35052 | 176324.5 | 0 | 164993.56 | 179373.81 | 29765.629 |
| GPC3 | P51654-2 | 0 | 0 | 0 | 0 | 0 |
| GPC4 | O75487 | 492622.75 | 522213.7 | 540353.44 | 422111.97 | 244804.33 |
| GPC4 | O75487-2 | 0 | 0 | 0 | 0 | 0 |
| GPC6 | Q9Y625 | 610823.5 | 139639.34 | 664802.038 | 540252.9 | 249617.95 |
| GPCPD1 | Q9NPB8 | 0 | 0 | 0 | 0 | 0 |
| GPD1 | P21695 | 0 | 142279.84 | 0 | 0 | 118798.03 |
| GPD1 | P21695-2 | 0 | 0 | 0 | 0 | 0 |
| GPD1L | Q8N335 | 0 | 0 | 0 | 157339.61 | 114184 |
| GPD2 | P43304 | 204837.23 | 0 | 148055.16 | 120979.81 | 90388.53 |
| GPD2 | P43304-2 | 50734.133 | 67041.07 | 66090.28 | 72008.34 | 63398.348 |
| GPHN | Q9NQX3-2 | 0 | 0 | 56007.285 | 0 | 88735.805 |
| GPI | P06744 | 1368814.39 | 990879.6 | 1009772.5 | 1082272.9 | 1065542.8 |
| GPKOW | Q92917 | 154245.997 | 0 | 97194.76 | 98794.11 | 0 |
| GPM6B | Q13491-2 | 0 | 0 | 0 | 0 | 0 |
| GPN1 | Q9HCN4-5 | 0 | 0 | 0 | 0 | 0 |
| GPNMB | Q14956-2 | 0 | 0 | 0 | 0 | 0 |
| GPR180 | Q86V85 | 0 | 0 | 0 | 0 | 0 |
| GPR89A | B7ZAQ6-2 | 0 | 0 | 0 | 0 | 0 |
| GPS1 | Q13098-5 | 73606.66 | 185682.17 | 117351.39 | 116648.75 | 0 |
| GPS2 | Q13227-2 | 0 | 0 | 0 | 0 | 0 |

| Gene | ID | s1_16 | s2_21 | s2_22 | s2_23 | s3_31 |
|---|---|---|---|---|---|---|
| GPSM1 | Q86YR5-4 | 0 | 0 | 84742.04 | 0 | 0 |
| GPSM1 | Q86YR5 | 20646.668 | 0 | 0 | 0 | 0 |
| GPT | P24298 | 0 | 0 | 0 | 0 | 0 |
| GPT2 | Q8TD30-2 | 0 | 0 | 0 | 0 | 0 |
| GPX1 | P07203 | 141777.44 | 151088.23 | 239130.6 | 0 | 133477.73 |
| GPX3 | P22352 | 0 | 0 | 0 | 0 | 0 |
| GPX4 | P36969-2 | 53624.793 | 183866.77 | 173709.88 | 0 | 0 |
| GPX7 | Q96SL4 | 36557.75 | 409404.1 | 297148.28 | 546975.5 | 450481.66 |
| GPX8 | Q8TED1 | 0 | 257826.045 | 618122.634 | 353536.43 | 55793.008 |
| GRAMD1A | Q96CP6-2 | 0 | 0 | 0 | 0 | 0 |
| GRB2 | P62993 | 56020.48 | 223140.5 | 287615.78 | 104352.66 | 0 |
| GRHPR | Q9UBQ7 | 731551.602 | 341693.44 | 545358.06 | 655810.7 | 416390.12 |
| GRID1 | Q9ULK0 | 0 | 0 | 0 | 0 | 0 |
| GRIPAP1 | Q4V328 | 0 | 0 | 0 | 0 | 0 |
| GRK2 | P25098 | 0 | 0 | 0 | 0 | 0 |
| GRN | P28799-2 | 0 | 0 | 0 | 0 | 0 |
| GRPEL1 | Q9HAV7 | 0 | 0 | 0 | 0 | 0 |
| GRSF1 | Q12849 | 120141.64 | 0 | 81992.81 | 132761.17 | 85182.13 |
| GRSF1 | Q12849-5 | 0 | 0 | 0 | 0 | 0 |
| GRWD1 | Q9BQ67 | 394012.94 | 0 | 148964.1 | 242599.27 | 184918.48 |
| GSDMA | Q96QA5 | 0 | 0 | 0 | 0 | 0 |
| GSDMD | P57764 | 0 | 0 | 0 | 0 | 0 |
| GSDME | O60443 | 0 | 0 | 0 | 0 | 0 |
| GSK3A | P49840 | 0 | 0 | 474576.44 | 0 | 0 |
| GSK3B | P49841-2 | 0 | 0 | 0 | 0 | 0 |
| GSKIP | Q9P0R6 | 0 | 0 | 0 | 0 | 0 |
| GSN | P06396 | 869562.413 | 889157.35 | 2480637.3 | 1719322.205 | 1783295.205 |
| GSPT1 | P15170-3 | 277753.3 | 494492.22 | 196910.61 | 321451 | 230075.12 |
| GSPT1 | P15170-2 | 30857.693 | 0 | 0 | 0 | 0 |
| GSPT2 | Q8IYD1 | 138772.11 | 292816.44 | 116595.65 | 137540.14 | 163120.5 |
| GSR | P00390-2 | 325106.1 | 290053.75 | 213615.2 | 276972 | 188705.7 |
| GSS | P48637 | 480360.06 | 244293.11 | 325615.66 | 393618.3 | 269792.16 |
| GSS | P48637-2 | 0 | 0 | 0 | 0 | 0 |
| GSTA4 | O15217 | 0 | 0 | 0 | 0 | 0 |
| GSTK1 | Q9Y2Q3-2 | 0 | 157478.89 | 231145.2 | 0 | 0 |
| GSTM1 | P09488 | 540849.94 | 930328.25 | 1831259 | 441735.7 | 577759.2 |
| GSTM1 | P09488-2 | 0 | 0 | 0 | 0 | 0 |
| GSTM2 | P28161-2 | 1199037.555 | 2559615.136 | 2496096 | 1672459.402 | 697416.75 |
| GSTM3 | P21266 | 513847.06 | 456148.53 | 432658.16 | 539620 | 308256.56 |
| GSTM4 | Q03013-2 | 540849.94 | 930328.25 | 2014908.5 | 441735.7 | 548882.8 |
| GSTM5 | P46439 | 748190.75 | 950125 | 1149729.4 | 191298.12 | 1225055.1 |
| GSTO1 | P78417 | 0 | 418907.25 | 668273.56 | 90931.04 | 0 |
| GSTO1 | P78417-3 | 0 | 0 | 0 | 0 | 0 |

| Gene | ID | s1_16 | s2_21 | s2_22 | s2_23 | s3_31 |
|---|---|---|---|---|---|---|
| GSTP1 | P09211 | 10835439.88 | 3125049.5 | 6330153.555 | 4342409.19 | 1890054.755 |
| GSTT1 | P30711 | 0 | 0 | 0 | 0 | 0 |
| GSTT1 | P30711-2 | 0 | 0 | 0 | 0 | 0 |
| GSTT2 | P0CG29 | 0 | 0 | 130951.27 | 0 | 0 |
| GSTZ1 | O43708-2 | 125926.01 | 0 | 0 | 77651.195 | 0 |
| GTF2A1 | P52655 | 0 | 0 | 0 | 0 | 0 |
| GTF2B | Q00403 | 809527.94 | 0 | 493368.2 | 0 | 0 |
| GTF2E1 | P29083 | 0 | 0 | 0 | 0 | 0 |
| GTF2E2 | P29084 | 0 | 0 | 36946.53 | 77435.75 | 0 |
| GTF2F1 | P35269 | 225958.2 | 193738.36 | 196649.1 | 0 | 129274.18 |
| GTF2F2 | P13984 | 148337.9 | 0 | 86591.625 | 0 | 0 |
| GTF2I | P78347-2 | 947824.28 | 628377.37 | 584840.62 | 448526.1 | 191765.6 |
| GTF3C1 | Q12789-3 | 0 | 0 | 31400.408 | 0 | 0 |
| GTF3C2 | Q8WUA4 | 0 | 0 | 0 | 0 | 0 |
| GTF3C3 | Q9Y5Q9 | 0 | 0 | 0 | 0 | 0 |
| GTF3C4 | Q9UKN8 | 0 | 0 | 37865.58 | 0 | 0 |
| GTF3C5 | Q9Y5Q8-2 | 0 | 0 | 0 | 0 | 0 |
| GTPBP1 | O00178 | 113578.55 | 0 | 117043.27 | 174528.06 | 98271.64 |
| GTPBP10 | A4D1E9-2 | 0 | 0 | 0 | 0 | 0 |
| GTPBP4 | Q9BZE4 | 28990.287 | 0 | 93717.805 | 55153.82 | 58211.555 |
| GTPBP4 | Q9BZE4-2 | 0 | 0 | 0 | 0 | 0 |
| GTPBP6 | O43824 | 0 | 0 | 0 | 0 | 0 |
| GUF1 | Q8N442 | 0 | 0 | 0 | 0 | 0 |
| GUK1 | Q16774-2 | 151098.1 | 0 | 126984.336 | 139021.52 | 129748.76 |
| GULP1 | Q9UBP9-3 | 0 | 0 | 0 | 0 | 0 |
| GULP1 | Q9UBP9-2 | 0 | 0 | 0 | 0 | 0 |
| GUSB | P08236-2 | 0 | 0 | 0 | 0 | 0 |
| GXYLT1 | Q4G148-2 | 0 | 0 | 0 | 0 | 0 |
| GYG1 | P46976-2 | 0 | 136888.73 | 446177.03 | 444594.3 | 0 |
| GYG2 | O15488-2 | 150109.67 | 0 | 26449.305 | 0 | 0 |
| GYPA | P02724-2 | 0 | 0 | 0 | 0 | 241262.04 |
| GYPC | P04921-2 | 0 | 0 | 24390.172 | 205474.8 | 236785.58 |
| GYS1 | P13807 | 0 | 0 | 358644.614 | 456089.94 | 423550.029 |
| H1-0 | P07305 | 365601.28 | 1619005.8 | 1016896.1 | 0 | 0 |
| H1-0 | P07305-2 | 0 | 0 | 0 | 0 | 0 |
| H1-1 | Q02539 | 7988605 | 14789695 | 13110802 | 1666068.6 | 0 |
| H1-10 | Q92522 | 4544746.26 | 1268026.4 | 2578729.5 | 1375425.9 | 539641.9 |
| H1-2 | P16403 | 6979320.3 | 31053468 | 19410040 | 2046585.6 | 0 |
| H1-3 | P16402 | 7659474.1 | 36816856 | 18056254 | 2163693.8 | 0 |
| H1-4 | P10412 | 6955660.55 | 28989384.29 | 16948438 | 1976179.5 | 0 |
| H1-5 | P16401 | 160620.55 | 19694743.87 | 12414366 | 1568550.5 | 0 |
| H1-6 | P22492 | 0 | 30470388 | 16133820 | 1314393.8 | 0 |
| H2AC20 | Q16777 | 223652016 | 89277059.53 | 179487248.7 | 123750164.3 | 71463322.86 |

| Gene | ID | s1_16 | s2_21 | s2_22 | s2_23 | s3_31 |
|---|---|---|---|---|---|---|
| H2AC21 | Q8IUE6 | 222534980 | 37927263.53 | 98664048.66 | 93979898.34 | 94062559.06 |
| H2AC4 | P04908 | 224818304 | 88605243.53 | 177206704.7 | 126289892.3 | 70652458.86 |
| H2AX | P16104 | 219033447 | 39801727.67 | 99757436.18 | 90743666.5 | 87007770.57 |
| H2AZ1 | P0C0S5 | 22426971.12 | 139191440 | 22121210 | 4242710 | 82914.08 |
| H2BC12 | O60814 | 39232246 | 103641184.8 | 77254315.8 | 35831105.66 | 5578007.81 |
| H2BC20P | Q6DN03 | 1208807.2 | 6511856.5 | 1217531 | 481954.44 | 94764.61 |
| H2BC5 | P58876 | 1760150.5 | 94389.87 | 108942.51 | 66488.89 | 0 |
| H3-3A | P84243 | 12337076 | 14322808 | 1706488.5 | 627121.25 | 198394.67 |
| H3C1 | P68431 | 1829860.25 | 5565124.5 | 1565837.6 | 1095274.73 | 408073.03 |
| H3C15 | Q71DI3 | 13567123.5 | 12645816 | 1760406.6 | 534857.2 | 116264.321 |
| H4C1 | P62805 | 34707613.42 | 47849888.58 | 25925948.75 | 5370559.69 | 960227.164 |
| H6PD | O95479-2 | 175615.95 | 420870.34 | 298839.56 | 232648.94 | 167227.61 |
| HAAO | P46952 | 0 | 0 | 52757.55 | 0 | 0 |
| HACD1 | B0YJ81 | 0 | 0 | 0 | 0 | 0 |
| HACD2 | Q6Y1H2 | 0 | 0 | 0 | 0 | 0 |
| HACD3 | Q9P035 | 918658.25 | 718956.5 | 858407.17 | 154947.84 | 703399.05 |
| HADH | Q16836-2 | 1103108.957 | 485296.34 | 435007.22 | 617781.94 | 401278.16 |
| HADHA | P40939 | 1244103.025 | 746608.888 | 1155035.755 | 1284889.72 | 914435.99 |
| HADHB | P55084-2 | 628556.52 | 450905.25 | 508966.57 | 482234.6 | 395532.3 |
| HAGH | Q16775-2 | 0 | 0 | 0 | 64367.668 | 112585.695 |
| HAL | P42357-2 | 0 | 0 | 0 | 0 | 0 |
| HAPLN1 | P10915 | 1512713.55 | 2988473.66 | 2879237.54 | 1756228.09 | 0 |
| HAPLN3 | Q96S86 | 40458.516 | 629513.15 | 221424.89 | 105183.36 | 0 |
| HARS | P12081 | 657654.395 | 170871.73 | 466988.44 | 626545 | 444117.44 |
| HARS2 | P49590-2 | 328073.9 | 174403.17 | 276846.9 | 258252.1 | 0 |
| HAT1 | O14929 | 257434.08 | 0 | 126978.06 | 209221.1 | 118125.164 |
| HAT1 | O14929-2 | 0 | 0 | 0 | 0 | 0 |
| HAUS1 | Q96CS2 | 0 | 0 | 0 | 0 | 0 |
| HAUS3 | Q68CZ6 | 0 | 0 | 0 | 0 | 0 |
| HAUS4 | Q9H6D7-2 | 0 | 0 | 0 | 0 | 0 |
| HAUS6 | Q7Z4H7-2 | 0 | 0 | 0 | 0 | 0 |
| HBA1 | P69905 | 4512755.63 | 34397918.78 | 62500468.41 | 60765656.26 | 70299550.53 |
| HBB | P68871 | 2024618.623 | 44080381.1 | 88575020.59 | 13213442.89 | 6471153.24 |
| HBD | P02042 | 1177213.684 | 13483833.6 | 42439778.28 | 5894316.87 | 2883519.294 |
| HBE1 | P02100 | 5780440.6 | 61027014 | 40332228 | 12815300 | 1430486 |
| HBG1 | P69891 | 5699646.33 | 202389018 | 101551256.1 | 95407623.22 | 113336171.2 |
| HBG2 | P69892 | 5713731.23 | 204334387.4 | 102207091.6 | 97551130.82 | 122853425.7 |
| HBM | Q6B0K9 | 0 | 0 | 402278.9 | 359629.25 | 634614.6 |
| HBQ1 | P09105 | 0 | 0 | 0 | 0 | 0 |
| HBS1L | Q9Y450-4 | 95591.83 | 0 | 71898.62 | 0 | 0 |
| HBZ | P02008 | 1159856.484 | 15230724.49 | 8619734.78 | 1307814.36 | 106117.85 |
| HCCS | P53701 | 0 | 0 | 0 | 0 | 0 |
| HCFC1 | P51610 | 355346.17 | 481614.69 | 396924.88 | 240416.796 | 84996.945 |

| Gene | ID | s1_16 | s2_21 | s2_22 | s2_23 | s3_31 |
|---|---|---|---|---|---|---|
| HCFC1 | P51610-2 | 0 | 0 | 0 | 0 | 0 |
| HCFC2 | Q9Y5Z7 | 0 | 0 | 0 | 0 | 0 |
| HCLS1 | P14317 | 0 | 0 | 0 | 0 | 0 |
| HDAC1 | Q13547 | 78128.82 | 444863.32 | 315520.49 | 127956.603 | 31316.203 |
| HDAC2 | Q92769 | 413595.405 | 288069.73 | 591793.634 | 298457.13 | 269669.582 |
| HDAC2 | Q92769-3 | 40818.465 | 0 | 0 | 0 | 0 |
| HDAC4 | P56524 | 0 | 0 | 0 | 0 | 0 |
| HDAC6 | Q9UBN7 | 0 | 0 | 21684.12 | 121900.37 | 96712.41 |
| HDAC6 | Q9UBN7-2 | 0 | 0 | 0 | 0 | 0 |
| HDAC8 | Q9BY41 | 0 | 0 | 0 | 0 | 0 |
| HDDC2 | Q7Z4H3-2 | 0 | 0 | 191270.22 | 0 | 0 |
| HDGF | P51858 | 1843313.6 | 718016.44 | 1480628.2 | 620474.56 | 461197.6 |
| HDGF | P51858-2 | 109799.01 | 0 | 0 | 0 | 0 |
| HDGFL2 | Q7Z4V5-2 | 1295070.63 | 100643.734 | 1082237.5 | 858307.4 | 761079.4 |
| HDGFL2 | Q7Z4V5-3 | 1295070.63 | 100643.734 | 1082237.5 | 858307.4 | 761079.4 |
| HDGFL3 | Q9Y3E1 | 1757399.673 | 47178.73 | 1265338.4 | 1319124.8 | 683973.3 |
| HDHD2 | Q9H0R4 | 122515.414 | 0 | 66525.29 | 117736.59 | 110677.06 |
| HDHD5 | Q9BXW7-2 | 0 | 0 | 66992.54 | 0 | 149782.69 |
| HDLBP | Q00341 | 711365.675 | 451059.74 | 950503.03 | 1203694.436 | 858206.54 |
| HEATR1 | Q9H583 | 68581.734 | 0 | 72114.883 | 0 | 0 |
| HEATR5A | Q86XA9-2 | 0 | 0 | 0 | 0 | 0 |
| HEBP1 | Q9NRV9 | 107211.56 | 427351.8 | 230917.45 | 124624.07 | 102569.055 |
| HEBP2 | Q9Y5Z4 | 484784.64 | 206259.83 | 305682.4 | 0 | 0 |
| HECTD1 | Q9ULT8 | 0 | 0 | 92211.023 | 113043.305 | 83647.8 |
| HELLS | Q9NRZ9-2 | 0 | 0 | 0 | 0 | 0 |
| HELZ | P42694-2 | 0 | 0 | 0 | 0 | 35223.55 |
| HEPHL1 | Q6MZM0 | 0 | 0 | 0 | 0 | 0 |
| HERC4 | Q5GLZ8-2 | 0 | 0 | 0 | 0 | 0 |
| HEXA | P06865 | 0 | 0 | 109831.94 | 91155.5 | 0 |
| HEXB | P07686 | 216917.86 | 128076.25 | 132867.6 | 0 | 0 |
| HEXIM1 | O94992 | 0 | 0 | 0 | 0 | 0 |
| HGH1 | Q9BTY7 | 0 | 0 | 0 | 0 | 0 |
| HGS | O14964-2 | 0 | 0 | 0 | 0 | 0 |
| HGS | O14964 | 0 | 0 | 0 | 0 | 0 |
| HHATL | Q9HCP6 | 0 | 0 | 0 | 0 | 0 |
| HIBADH | P31937 | 265192.6 | 585282.4 | 253905.64 | 192188.34 | 208298.72 |
| HIBCH | Q6NVY1 | 185001.8 | 177082.75 | 167339.86 | 0 | 0 |
| HIBCH | Q6NVY1-2 | 0 | 0 | 0 | 0 | 0 |
| HIC1 | Q14526-2 | 0 | 42728.137 | 61506.547 | 0 | 51254.27 |
| HIF1AN | Q9NWT6 | 0 | 0 | 0 | 0 | 0 |
| HIGD1A | Q9Y241 | 0 | 0 | 0 | 0 | 0 |
| HIGD2A | Q9BW72 | 0 | 0 | 0 | 56500.992 | 58411.27 |
| HIKESHI | Q53FT3 | 0 | 0 | 0 | 0 | 0 |

| Gene | ID | s1_16 | s2_21 | s2_22 | s2_23 | s3_31 |
|---|---|---|---|---|---|---|
| HINT1 | P49773 | 725570.783 | 464473.84 | 332462.56 | 278492.47 | 135025.22 |
| HINT2 | Q9BX68 | 256788.6 | 0 | 216468.62 | 218397.69 | 0 |
| HINT3 | Q9NQE9 | 0 | 0 | 0 | 0 | 0 |
| HIP1 | O00291-3 | 136027.11 | 0 | 130004.984 | 115524.29 | 89885.43 |
| HK1 | P19367 | 190611.48 | 287323.328 | 167830.85 | 343792.227 | 249859.182 |
| HK2 | P52789 | 0 | 0 | 0 | 0 | 0 |
| HLA-A | P04439-2 | 0 | 0 | 111473.25 | 0 | 0 |
| HLA-B | P01889 | 0 | 0 | 0 | 0 | 0 |
| HLA-DRA | P01903 | 0 | 0 | 0 | 0 | 0 |
| HM13 | Q8TCT9-5 | 0 | 69056.266 | 71324.04 | 69612.1 | 49254.273 |
| HMBOX1 | Q6NT76-2 | 0 | 0 | 0 | 0 | 0 |
| HMBS | P08397-2 | 0 | 33623.91 | 43545.86 | 109513.15 | 195342.64 |
| HMCN1 | Q96RW7-2 | 0 | 24266.75 | 26507.787 | 0 | 0 |
| HMCN2 | Q8NDA2-2 | 0 | 0 | 0 | 0 | 0 |
| HMCN2 | Q8NDA2 | 0 | 0 | 0 | 0 | 0 |
| HMG20A | Q9NP66 | 415532.396 | 0 | 127507.055 | 0 | 0 |
| HMG20B | Q9P0W2-2 | 0 | 0 | 0 | 0 | 0 |
| HMGA1 | P17096-3 | 0 | 0 | 0 | 0 | 0 |
| HMGA1 | P17096-2 | 0 | 0 | 0 | 0 | 0 |
| HMGA2 | P52926 | 0 | 199967.36 | 141462.12 | 0 | 0 |
| HMGA2 | P52926-2 | 0 | 0 | 0 | 0 | 0 |
| HMGB1 | P09429 | 2710306.47 | 7789065 | 3807449.5 | 582755.8 | 46158.434 |
| HMGB2 | P26583 | 1405023.5 | 3915433.2 | 3045363.2 | 689471.1 | 0 |
| HMGB3 | O15347 | 300960.28 | 561019.06 | 333465.4 | 0 | 0 |
| HMGCL | P35914 | 179893.23 | 0 | 177065.95 | 154854.45 | 166815.2 |
| HMGCS1 | Q01581 | 141115.02 | 0 | 110513.266 | 0 | 0 |
| HMGCS2 | P54868-2 | 0 | 0 | 0 | 0 | 0 |
| HMGN1 | P05114 | 0 | 0 | 0 | 0 | 0 |
| HMGN3 | Q15651 | 0 | 0 | 0 | 0 | 0 |
| HMGN5 | P82970 | 148950.31 | 0 | 55497.633 | 0 | 0 |
| HMGXB4 | Q9UGU5 | 0 | 0 | 0 | 0 | 0 |
| HMOX1 | P09601 | 0 | 0 | 0 | 0 | 0 |
| HMOX2 | P30519 | 124043.984 | 30755.887 | 161335.82 | 246965.755 | 170099.07 |
| HNMT | P50135 | 0 | 0 | 57977.383 | 120945.93 | 0 |
| HNRNPA0 | Q13151 | 7816292.3 | 2603639.15 | 3990183.798 | 2892610.04 | 1433800.87 |
| HNRNPA1 | P09651 | 10947521 | 6038262 | 10918616 | 7928827 | 2980452 |
| HNRNPA1 | P09651-2 | 15170685.5 | 6312498.78 | 10778361.82 | 8227897.464 | 3216607.354 |
| HNRNPA2B1 | P22626 | 18688491.7 | 3887508.06 | 13168609.16 | 7615809.61 | 4180506.555 |
| HNRNPA3 | P51991 | 5438046.9 | 3767674.18 | 6486982.52 | 4218024.41 | 2228738.39 |
| HNRNPA3 | P51991-2 | 4881510.1 | 3621953.7 | 6373151.69 | 4201792.41 | 2140010.3 |
| HNRNPAB | Q99729-2 | 1949956.86 | 802381.44 | 1467294.4 | 1144414.8 | 1373243 |
| HNRNPC | P07910 | 12878957.1 | 6033600.38 | 6060586.66 | 3428377.82 | 1155273.44 |
| HNRNPC | P07910-2 | 10698858.44 | 2552833.45 | 4108993.08 | 2808518.28 | 1087819.05 |

| Gene | ID | s1_16 | s2_21 | s2_22 | s2_23 | s3_31 |
|---|---|---|---|---|---|---|
| HNRNPCL1 | O60812 | 4765082.5 | 7021382.5 | 10069251 | 2092672.6 | 0 |
| HNRNPD | Q14103-3 | 3961754.58 | 1956193.8 | 4237259.5 | 2448009.5 | 2042121.14 |
| HNRNPDL | O14979-2 | 1433133.4 | 1050285.8 | 2141722 | 1177465.6 | 657520 |
| HNRNPDL | O14979 | 248855.73 | 0 | 0 | 0 | 0 |
| HNRNPF | P52597 | 4055525.36 | 907992.82 | 3258482.64 | 2733900.22 | 2411782.346 |
| HNRNPH1 | P31943 | 6311202.1 | 1869242.605 | 4674820.575 | 3501233.52 | 2316216.51 |
| HNRNPH2 | P55795 | 3326757.85 | 1667754.6 | 2860608.74 | 2433292.82 | 1935146.11 |
| HNRNPH3 | P31942 | 2312949.56 | 550835.04 | 2087727.22 | 1172782.07 | 868760.18 |
| HNRNPH3 | P31942-2 | 236054.52 | 34506.574 | 33180.4 | 26513.988 | 0 |
| HNRNPK | P61978-2 | 12499538.6 | 4073783.34 | 12106027.7 | 9988827.13 | 5670996.65 |
| HNRNPK | P61978-3 | 13037152.5 | 4703103.64 | 12467827.7 | 9728133.39 | 5678894.06 |
| HNRNPL | P14866 | 2365360.81 | 1961370.38 | 2528977.46 | 1188947.514 | 529602.44 |
| HNRNPLL | Q8WVV9-4 | 199072.665 | 103498.44 | 118693.16 | 125793.52 | 93173.64 |
| HNRNPM | P52272 | 6998260.1 | 4299990.5 | 6005743.5 | 3961712.86 | 1947446.96 |
| HNRNPM | P52272-2 | 459972.66 | 46751.75 | 46281.164 | 43308.81 | 38811.742 |
| HNRNPR | O43390 | 2524857.97 | 1795372.76 | 3182637.848 | 1177327.62 | 572380.8 |
| HNRNPR | O43390-2 | 2417059.1 | 2108080.27 | 2840908.258 | 1220218.414 | 622428.295 |
| HNRNPU | Q00839-2 | 2976158.2 | 5315585.61 | 5734377.78 | 4923661.73 | 3703471.06 |
| HNRNPU | Q00839 | 3160333.5 | 380425.6 | 325444.9 | 376487.56 | 266610.97 |
| HNRNPUL1 | Q9BUJ2-2 | 173853.385 | 322108.19 | 790152.759 | 402173.017 | 385831.814 |
| HNRNPUL2 | Q1KMD3 | 768432.36 | 770565.246 | 843797.337 | 664855.346 | 642207.923 |
| HOMER1 | Q86YM7-2 | 0 | 0 | 0 | 0 | 0 |
| HOMER3 | Q9NSC5-2 | 0 | 0 | 67199.57 | 0 | 42615.605 |
| HOOK3 | Q86VS8 | 0 | 62963.73 | 64877.46 | 138313.3 | 0 |
| HOXA10 | P31260 | 0 | 0 | 0 | 0 | 0 |
| HOXA11 | P31270 | 0 | 0 | 0 | 0 | 0 |
| HOXA13 | P31271 | 0 | 0 | 0 | 0 | 0 |
| HOXC11 | O43248 | 0 | 0 | 0 | 0 | 0 |
| HOXD12 | P35452 | 0 | 0 | 0 | 0 | 0 |
| HOXD13 | P35453 | 29365.574 | 47258.426 | 109974.784 | 0 | 0 |
| HOXD9 | P28356 | 0 | 0 | 0 | 0 | 0 |
| HP | P00738 | 0 | 0 | 517075.8 | 0 | 0 |
| HP1BP3 | Q5SSJ5 | 461055.36 | 1374186.4 | 581870.8 | 258590.31 | 0 |
| HPF1 | Q9NWY4 | 230351.73 | 0 | 172636.33 | 112910.83 | 0 |
| HPGDS | O60760 | 0 | 0 | 0 | 0 | 0 |
| HPR | P00739-2 | 0 | 0 | 393661.22 | 0 | 0 |
| HPRT1 | P00492 | 0 | 173002.94 | 227034.7 | 280830.2 | 229153.33 |
| HPSE2 | Q8WWQ2-3 | 0 | 0 | 0 | 0 | 0 |
| HPX | P02790 | 0 | 0 | 127246.27 | 201496.86 | 440809.9 |
| HRC | P23327 | 0 | 228342.2 | 135232.02 | 101075.92 | 117238.87 |
| HRG | P04196 | 0 | 0 | 77148.06 | 173319.6 | 111033.99 |
| HRH2 | P25021-2 | 0 | 0 | 0 | 0 | 0 |
| HRNR | Q86YZ3 | 0 | 0 | 0 | 0 | 0 |

| Gene | ID | s1_16 | s2_21 | s2_22 | s2_23 | s3_31 |
|---|---|---|---|---|---|---|
| HS1BP3 | Q53T59 | 0 | 0 | 66004.14 | 0 | 90114.09 |
| HS2ST1 | Q7LGA3 | 0 | 0 | 0 | 0 | 0 |
| HSBP1 | O75506 | 0 | 0 | 0 | 0 | 63261.293 |
| HSD17B10 | Q99714 | 2336677.91 | 277709.99 | 1520183.4 | 1369137.69 | 1052569.307 |
| HSD17B11 | Q8NBQ5 | 0 | 0 | 0 | 0 | 0 |
| HSD17B12 | Q53GQ0 | 251742.23 | 209485.05 | 445569.316 | 321704.525 | 180962.38 |
| HSD17B4 | P51659 | 543164.483 | 200678.14 | 390279.7 | 316479.8 | 289475.9 |
| HSD17B8 | Q92506 | 0 | 0 | 0 | 0 | 0 |
| HSD3B1 | P14060 | 0 | 0 | 0 | 0 | 0 |
| HSDL1 | Q3SXM5 | 0 | 0 | 0 | 0 | 0 |
| HSDL2 | Q6YN16 | 426940.218 | 76337.34 | 333028.28 | 351652.75 | 353763.94 |
| HSDL2 | Q6YN16-2 | 0 | 0 | 0 | 0 | 0 |
| HSF1 | Q00613-2 | 0 | 0 | 0 | 0 | 0 |
| HSP90AA1 | P07900-2 | 3372501.37 | 2765588.7 | 3815519.867 | 2219911.14 | 1368693.805 |
| HSP90AA4P | Q58FG1 | 3095448.5 | 1653409.2 | 4220156.5 | 2971645.5 | 723696.25 |
| HSP90AB1 | P08238 | 4607665.81 | 4056708.104 | 6466536.91 | 4152880.83 | 1680319.016 |
| HSP90AB3P | Q58FF7 | 4240055 | 2469295.8 | 4818215 | 3091753.2 | 1233833 |
| HSP90AB4P | Q58FF6 | 991987.25 | 1361226.2 | 1574068.1 | 505746.53 | 215563.83 |
| HSP90B1 | P14625 | 6822954.08 | 9838492.09 | 8254582.17 | 5976378.27 | 3953884.65 |
| HSPA12A | O43301 | 0 | 146156.56 | 134310.05 | 269558.25 | 215455.25 |
| HSPA12B | Q96MM6 | 121365.013 | 183616.716 | 145915.56 | 222011.492 | 146537.28 |
| HSPA13 | P48723 | 337225.97 | 0 | 151726.34 | 134272.25 | 0 |
| HSPA14 | Q0VDF9 | 145517.36 | 0 | 59493.03 | 102866.44 | 0 |
| HSPA1A | P0DMV8 | 2239660.535 | 1463705.8 | 2403795.83 | 1429734.98 | 1402815.43 |
| HSPA2 | P54652 | 3041398.79 | 4811983.44 | 2866168.18 | 1378823.83 | 267755.93 |
| HSPA4 | P34932 | 1395818.533 | 410524.8 | 1135682 | 810085.644 | 489413.34 |
| HSPA4L | O95757 | 627975.56 | 288015.22 | 428312.03 | 423180.4 | 187242.73 |
| HSPA5 | P11021 | 7200339.34 | 6458518.386 | 10697215.66 | 4676053.3 | 1052886.47 |
| HSPA6 | P17066 | 1415549.1 | 3701027.28 | 3655872.32 | 1410562.32 | 87935.215 |
| HSPA8 | P11142 | 7035411.37 | 8261308.466 | 9870262.943 | 4788075.61 | 1789480.92 |
| HSPA9 | P38646 | 1188974.926 | 841331.44 | 1149675.41 | 604123.77 | 308360.274 |
| HSPB1 | P04792 | 3410417.86 | 6421168.41 | 6125489.94 | 7088770.625 | 4608409.23 |
| HSPB11 | Q9Y547 | 571098.5 | 0 | 138263.56 | 306599.8 | 166245.92 |
| HSPB2 | Q16082 | 0 | 1465343.1 | 976309.4 | 1720119.04 | 2099844.97 |
| HSPB3 | Q12988 | 0 | 0 | 138003.44 | 0 | 130432.11 |
| HSPB6 | O14558 | 0 | 0 | 432908.3 | 1366819.6 | 1850658.52 |
| HSPB7 | Q9UBY9 | 0 | 0 | 345705.13 | 770978.85 | 686649.69 |
| HSPB7 | Q9UBY9-2 | 0 | 0 | 0 | 0 | 0 |
| HSPB8 | Q9UJY1 | 0 | 0 | 0 | 0 | 0 |
| HSPBP1 | Q9NZL4 | 155727.11 | 0 | 212746.38 | 150279.62 | 0 |
| HSPD1 | P10809 | 4529963.68 | 1516343.255 | 1997247 | 2187984.86 | 1551804.86 |
| HSPE1 | P61604 | 1148526.84 | 868601.4 | 1778142.8 | 439579.3 | 151218.58 |
| HSPG2 | P98160 | 531546.87 | 834661.15 | 802190.404 | 882960.286 | 792268.06 |

| Gene | ID | s1_16 | s2_21 | s2_22 | s2_23 | s3_31 |
|---|---|---|---|---|---|---|
| HSPH1 | Q92598-2 | 552407.99 | 470595.6 | 612062.94 | 462454.97 | 243082.1 |
| HTATSF1 | O43719 | 216026.555 | 102230.03 | 111388.67 | 79403.016 | 0 |
| HTD2 | P86397 | 0 | 0 | 0 | 0 | 0 |
| HTR5A | P47898 | 0 | 0 | 0 | 0 | 0 |
| HTRA2 | O43464-2 | 0 | 0 | 0 | 0 | 47333.66 |
| HTT | P42858 | 0 | 0 | 48120.387 | 138670.34 | 121584.445 |
| HUS1 | O60921-2 | 0 | 0 | 0 | 0 | 0 |
| HUWE1 | Q7Z6Z7-2 | 204559.78 | 134046.006 | 221821.923 | 246684.42 | 215295.83 |
| HYI | Q5T013-3 | 0 | 0 | 69803.45 | 0 | 0 |
| HYOU1 | Q9Y4L1 | 1542645.157 | 302213.75 | 711446.56 | 894702.6 | 682342.3 |
| HYPK | Q9NX55 | 0 | 0 | 91456.15 | 0 | 0 |
| IAH1 | Q2TAA2-2 | 0 | 0 | 0 | 0 | 0 |
| IARS1 | P41252 | 494232.683 | 960304.67 | 524867.835 | 699004.84 | 538965.82 |
| IARS2 | Q9NSE4 | 0 | 0 | 142726.2 | 65618.02 | 0 |
| IBA57 | Q5T440 | 0 | 0 | 61034.43 | 0 | 0 |
| ICMT | O60725 | 0 | 0 | 0 | 0 | 0 |
| ID1 | P41134-2 | 0 | 0 | 0 | 0 | 0 |
| IDE | P14735 | 0 | 0 | 0 | 0 | 0 |
| IDH1 | O75874 | 536108.4 | 226155.83 | 572365.25 | 327278.97 | 360367.06 |
| IDH2 | P48735 | 2669109.878 | 2061799.525 | 4576680.28 | 1959549.84 | 1146114.373 |
| IDH3A | P50213-2 | 0 | 0 | 183348.77 | 271093.1 | 0 |
| IDH3B | O43837-2 | 89521.695 | 0 | 129994.2 | 0 | 0 |
| IDH3G | P51553 | 0 | 0 | 43590.566 | 110380.12 | 88321.59 |
| IDI1 | Q13907-2 | 357846.62 | 0 | 254353.78 | 242344.6 | 280098.6 |
| IDI2 | Q9BXS1 | 0 | 0 | 0 | 0 | 0 |
| IDUA | P35475-2 | 0 | 0 | 0 | 0 | 0 |
| IER3IP1 | Q9Y5U9 | 0 | 0 | 0 | 0 | 0 |
| IFI16 | Q16666-2 | 0 | 0 | 0 | 0 | 0 |
| IFIT1 | P09914-2 | 0 | 0 | 0 | 0 | 0 |
| IFIT5 | Q13325 | 0 | 0 | 68388.03 | 99394.75 | 105326.87 |
| IFITM1 | P13164 | 0 | 0 | 0 | 0 | 0 |
| IFT122 | Q9HBG6-3 | 0 | 0 | 0 | 0 | 0 |
| IFT122 | Q9HBG6-10 | 0 | 0 | 0 | 0 | 0 |
| IFT20 | Q8IY31-2 | 0 | 0 | 0 | 0 | 0 |
| IFT22 | Q9H7X7-2 | 0 | 0 | 47018.38 | 0 | 0 |
| IFT27 | Q9BW83-2 | 404220.47 | 276047.12 | 220091.92 | 210238.39 | 210501.75 |
| IFT57 | Q9NWB7 | 0 | 0 | 0 | 0 | 0 |
| IGBP1 | P78318 | 0 | 0 | 0 | 0 | 0 |
| IGDCC4 | Q8TDY8 | 0 | 0 | 0 | 0 | 0 |
| IGDCC4 | Q8TDY8-2 | 0 | 0 | 0 | 0 | 0 |
| IGF1R | P08069 | 0 | 0 | 0 | 0 | 0 |
| IGF2BP1 | Q9NZI8 | 5767112.454 | 2038630.66 | 2541948.94 | 1397222.655 | 326946.3 |
| IGF2BP2 | Q9Y6M1-1 | 2187149.24 | 776059.895 | 1539653.5 | 859323.533 | 527329.923 |

| Gene | ID | s1_16 | s2_21 | s2_22 | s2_23 | s3_31 |
|---|---|---|---|---|---|---|
| IGF2BP3 | O00425 | 1873712.189 | 386144.72 | 1567266.9 | 1122554.426 | 662700.596 |
| IGF2R | P11717 | 150930.36 | 284573.856 | 339485.404 | 375021.092 | 271361.553 |
| IGFN1 | Q86VF2-5 | 0 | 0 | 0 | 0 | 0 |
| IGHA1 | P01876 | 0 | 0 | 0 | 0 | 0 |
| IGHA2 | P01877 | 0 | 0 | 0 | 0 | 0 |
| IGHG1 | P01857 | 213029.198 | 199314.48 | 1979528 | 1452016.1 | 1116505.02 |
| IGHG2 | P01859 | 0 | 666800.8 | 420685.9 | 440329.03 | 502773.22 |
| IGHG3 | P01860 | 19243.305 | 764113.8 | 924361 | 434216.53 | 213758.36 |
| IGHG4 | P01861 | 15508.183 | 723631.5 | 842145 | 335187.3 | 43745.6 |
| IGHM | P01871 | 0 | 0 | 94431.87 | 0 | 0 |
| IGHM | P01871-2 | 0 | 0 | 0 | 0 | 0 |
| IGHV1-18 | A0A0C4DH31 | 0 | 0 | 0 | 0 | 0 |
| IGHV1-24 | A0A0C4DH33 | 0 | 0 | 0 | 0 | 0 |
| IGHV1-46 | P01743 | 0 | 0 | 0 | 0 | 0 |
| IGHV1-69D | A0A0B4J2H0 | 0 | 0 | 0 | 0 | 0 |
| IGHV2-70D | A0A0C4DH43 | 0 | 0 | 0 | 0 | 0 |
| IGHV3-23 | P01764 | 0 | 0 | 0 | 0 | 0 |
| IGHV3-7 | P01780 | 0 | 0 | 0 | 0 | 0 |
| IGHV3-9 | P01782 | 0 | 0 | 0 | 0 | 0 |
| IGHV4-4 | A0A075B6R2 | 0 | 0 | 0 | 0 | 0 |
| IGHV4-61 | A0A0C4DH41 | 0 | 0 | 0 | 0 | 0 |
| IGHV5-10-1 | A0A0J9YXX1 | 0 | 0 | 0 | 0 | 0 |
| IGHV5-51 | A0A0C4DH38 | 0 | 0 | 0 | 0 | 0 |
| IGHV6-1 | A0A0B4J1U7 | 0 | 0 | 0 | 0 | 0 |
| IGKC | P01834 | 0 | 407903.75 | 2043560.1 | 1142914.6 | 1224354.6 |
| IGKV1-27 | A0A075B6S5 | 0 | 0 | 0 | 0 | 0 |
| IGKV1-39 | P01597 | 0 | 0 | 0 | 0 | 0 |
| IGKV1-6 | A0A0C4DH72 | 0 | 0 | 0 | 0 | 0 |
| IGKV1D-13 | A0A0B4J2D9 | 0 | 0 | 0 | 0 | 0 |
| IGKV1D-33 | P01593 | 0 | 0 | 0 | 0 | 0 |
| IGKV2-40 | A0A087WW87 | 0 | 0 | 0 | 0 | 0 |
| IGKV2D-24 | A0A075B6R9 | 0 | 0 | 0 | 0 | 0 |
| IGKV3-20 | P01619 | 0 | 0 | 0 | 0 | 0 |
| IGKV3-7 | A0A075B6H7 | 0 | 0 | 0 | 0 | 0 |
| IGKV3D-11 | A0A0A0MRZ8 | 0 | 0 | 0 | 0 | 0 |
| IGKV3D-20 | A0A0C4DH25 | 0 | 0 | 0 | 0 | 0 |
| IGKV4-1 | P06312 | 0 | 0 | 0 | 0 | 0 |
| IGLC2 | P0DOY2 | 0 | 0 | 377093.56 | 0 | 0 |
| IGLC6 | P0CF74 | 0 | 0 | 0 | 0 | 0 |
| IGLL5 | B9A064 | 0 | 0 | 323399.66 | 0 | 0 |
| IGLON5 | A6NGN9 | 0 | 0 | 23351.172 | 0 | 0 |
| IGLV1-40 | P01703 | 0 | 0 | 0 | 0 | 0 |
| IGLV1-47 | P01700 | 0 | 0 | 0 | 0 | 0 |

| Gene | ID | s1_16 | s2_21 | s2_22 | s2_23 | s3_31 |
|---|---|---|---|---|---|---|
| IGLV2-11 | P01706 | 0 | 0 | 0 | 0 | 0 |
| IGLV3-19 | P01714 | 0 | 0 | 0 | 0 | 0 |
| IGLV3-9 | A0A075B6K5 | 0 | 0 | 0 | 0 | 0 |
| IGLV6-57 | P01721 | 0 | 0 | 0 | 0 | 0 |
| IGSF1 | Q8N6C5-2 | 0 | 0 | 0 | 0 | 0 |
| IGSF22 | Q8N9C0-2 | 0 | 0 | 0 | 0 | 0 |
| IGSF3 | O75054-2 | 0 | 0 | 97428.578 | 0 | 0 |
| IGSF8 | Q969P0-3 | 0 | 0 | 0 | 0 | 0 |
| IGSF8 | Q969P0-2 | 0 | 0 | 0 | 0 | 0 |
| IK | Q13123 | 26521.084 | 0 | 200198.08 | 187638.14 | 193818.798 |
| IKBIP | Q70UQ0-4 | 0 | 80093.66 | 0 | 0 | 20940.426 |
| IKBIP | Q70UQ0-2 | 0 | 0 | 0 | 0 | 0 |
| IKBKG | Q9Y6K9-2 | 0 | 0 | 0 | 0 | 0 |
| IL17B | Q9UHF5 | 0 | 0 | 0 | 0 | 0 |
| IL1RN | P18510-2 | 0 | 0 | 0 | 0 | 0 |
| IL6ST | P40189-3 | 0 | 0 | 0 | 0 | 0 |
| ILF2 | Q12905 | 1255787.81 | 913431.63 | 1830714.133 | 1017357.6 | 485194.4 |
| ILF3 | Q12906 | 2196832.1 | 2094659.98 | 1858430.8 | 1655994.95 | 1115507.4 |
| ILF3 | Q12906-7 | 1032122.24 | 111468.88 | 0 | 97587.55 | 100246 |
| ILK | Q13418-2 | 0 | 156490.36 | 291525.78 | 135004.75 | 0 |
| ILKAP | Q9H0C8 | 240994.22 | 0 | 205839.02 | 110662.586 | 0 |
| ILVBL | A1L0T0 | 0 | 40098.203 | 95085.725 | 137914.648 | 125742.782 |
| IMMT | Q16891-2 | 157098.27 | 271327.825 | 356095.75 | 299937.217 | 326407.716 |
| IMMT | Q16891-3 | 103038.52 | 233422.47 | 286199.8 | 266438.1 | 288310.56 |
| IMMT | Q16891 | 53195.113 | 37905.355 | 0 | 37342.28 | 38089.656 |
| IMP3 | Q9NV31 | 0 | 0 | 0 | 0 | 0 |
| IMP4 | Q96G21 | 0 | 0 | 0 | 0 | 0 |
| IMPA1 | P29218-3 | 194443.02 | 0 | 105015.695 | 0 | 0 |
| IMPA2 | O14732-2 | 0 | 0 | 0 | 0 | 0 |
| IMPACT | Q9P2X3 | 0 | 0 | 0 | 0 | 0 |
| IMPDH2 | P12268 | 497444.084 | 494460.654 | 536288.01 | 533665.06 | 326211.62 |
| INA | Q16352 | 8697894 | 1404184.22 | 798811.604 | 665588.577 | 569969.08 |
| INF2 | Q27J81-2 | 0 | 215631.79 | 145434.1 | 30240.797 | 107376.926 |
| ING1 | Q9UK53-2 | 0 | 0 | 0 | 0 | 0 |
| ING3 | Q9NXR8 | 0 | 0 | 0 | 0 | 0 |
| INMT | O95050-2 | 0 | 0 | 0 | 0 | 0 |
| INO80B | Q9C086 | 0 | 0 | 0 | 0 | 0 |
| INPP1 | P49441 | 0 | 0 | 0 | 0 | 0 |
| INPP4A | Q96PE3-2 | 0 | 0 | 43188.29 | 0 | 0 |
| INPP4B | O15327 | 0 | 0 | 72347.75 | 0 | 59803.035 |
| INPP5A | Q14642 | 0 | 0 | 0 | 0 | 0 |
| INPPL1 | O15357 | 0 | 0 | 80863.8 | 148259.157 | 175883.809 |
| INPPL1 | O15357-2 | 0 | 0 | 0 | 0 | 0 |

| Gene | ID | s1_16 | s2_21 | s2_22 | s2_23 | s3_31 |
|---|---|---|---|---|---|---|
| INTS1 | Q8N201 | 0 | 23778.56 | 32867.61 | 0 | 0 |
| INTS10 | Q9NVR2 | 0 | 0 | 0 | 0 | 0 |
| INTS11 | Q5TA45-2 | 0 | 0 | 0 | 0 | 0 |
| INTS12 | Q96CB8 | 0 | 0 | 0 | 0 | 0 |
| INTS2 | Q9H0H0 | 0 | 0 | 0 | 0 | 0 |
| INTS3 | Q68E01-2 | 0 | 0 | 45983.527 | 73828.75 | 0 |
| INTS4 | Q96HW7 | 0 | 0 | 0 | 0 | 0 |
| INTS4 | Q96HW7-3 | 0 | 0 | 0 | 0 | 0 |
| INTS5 | Q6P9B9 | 0 | 0 | 0 | 0 | 0 |
| INTS6 | Q9UL03-3 | 0 | 0 | 0 | 0 | 0 |
| INTS7 | Q9NVH2-2 | 0 | 0 | 0 | 0 | 0 |
| INTS8 | Q75QN2-2 | 0 | 0 | 0 | 0 | 0 |
| INTS9 | Q9NV88-2 | 0 | 0 | 0 | 0 | 0 |
| IPO11 | Q9UI26-2 | 0 | 0 | 0 | 0 | 0 |
| IPO4 | Q8TEX9-2 | 70543.234 | 0 | 79384.38 | 123197.178 | 82575.65 |
| IPO5 | O00410 | 514117.53 | 332737.842 | 392133.383 | 553960.334 | 422678.712 |
| IPO5 | O00410-3 | 0 | 58787.562 | 50747.883 | 51683.434 | 50486.492 |
| IPO7 | O95373 | 235502.05 | 205866.34 | 195976.39 | 217442.14 | 179297.73 |
| IPO8 | O15397 | 0 | 0 | 70699.125 | 131289.1 | 0 |
| IPO8 | O15397-2 | 0 | 0 | 0 | 0 | 0 |
| IPO9 | Q96P70 | 481477.1 | 283462 | 481836.19 | 421296.1 | 264164.88 |
| IQCD | Q96DY2-2 | 0 | 0 | 0 | 30149.068 | 39414.93 |
| IQGAP1 | P46940 | 388566.646 | 263670.132 | 695085.685 | 771228.754 | 769749.44 |
| IQGAP2 | Q13576 | 0 | 0 | 140121.62 | 174376.14 | 134576.86 |
| IQGAP3 | Q86VI3 | 0 | 0 | 0 | 0 | 0 |
| IQSEC1 | Q6DN90-2 | 0 | 0 | 0 | 0 | 0 |
| IQSEC1 | Q6DN90-3 | 0 | 0 | 0 | 0 | 0 |
| IREB2 | P48200 | 0 | 0 | 0 | 0 | 0 |
| IRF2BP1 | Q8IU81 | 73008.84 | 39336.52 | 159046.21 | 65911.95 | 65362.51 |
| IRF2BP2 | Q7Z5L9-2 | 101777.83 | 72024.59 | 126940.37 | 63209.77 | 40163.38 |
| IRF2BPL | Q9H1B7 | 379009.557 | 236666.886 | 318015.26 | 79971.93 | 53519.33 |
| IRF3 | Q14653 | 0 | 0 | 0 | 0 | 0 |
| IRGQ | Q8WZA9 | 734160.8 | 53896.55 | 321819.7 | 334903.66 | 355813.06 |
| ISCA2 | Q86U28 | 0 | 0 | 0 | 0 | 0 |
| ISCU | Q9H1K1-2 | 0 | 0 | 0 | 0 | 0 |
| ISG15 | P05161 | 106131.47 | 0 | 0 | 0 | 0 |
| ISLR | O14498 | 0 | 349205.78 | 350093.17 | 280598.84 | 0 |
| ISOC1 | Q96CN7 | 244519.53 | 97895.72 | 114373 | 189832.17 | 113161.13 |
| ISOC2 | Q96AB3 | 140474.17 | 0 | 81381.4 | 95706.21 | 112880.31 |
| ISOC2 | Q96AB3-2 | 0 | 0 | 0 | 0 | 0 |
| IST1 | P53990 | 0 | 98483.25 | 66405.336 | 0 | 169358.92 |
| IST1 | P53990-2 | 0 | 0 | 0 | 0 | 0 |
| ISY1 | Q9ULR0-1 | 0 | 0 | 0 | 0 | 0 |

| Gene | ID | s1_16 | s2_21 | s2_22 | s2_23 | s3_31 |
|---|---|---|---|---|---|---|
| ISYNA1 | Q9NPH2-2 | 1028804.751 | 226441.31 | 501332.94 | 834358.674 | 481343.7 |
| ITCH | Q96J02-2 | 0 | 0 | 0 | 0 | 0 |
| ITGA1 | P56199 | 0 | 0 | 43988.547 | 0 | 0 |
| ITGA10 | O75578 | 0 | 0 | 34803 | 0 | 0 |
| ITGA2 | P17301 | 0 | 0 | 64976.895 | 127986.55 | 87056.98 |
| ITGA2B | P08514-3 | 0 | 0 | 0 | 0 | 0 |
| ITGA4 | P13612 | 0 | 0 | 0 | 0 | 0 |
| ITGA5 | P08648 | 299561.47 | 911811 | 333811.62 | 366386.5 | 264470.94 |
| ITGA6 | P23229-2 | 0 | 0 | 141685.12 | 204463.39 | 117991.85 |
| ITGA7 | Q13683-10 | 0 | 0 | 0 | 0 | 229896.722 |
| ITGA7 | Q13683-3 | 0 | 0 | 0 | 0 | 0 |
| ITGA7 | Q13683-7 | 0 | 0 | 0 | 0 | 229896.722 |
| ITGA8 | P53708 | 0 | 0 | 0 | 0 | 0 |
| ITGA9 | Q13797 | 0 | 0 | 0 | 0 | 0 |
| ITGAM | P11215-2 | 0 | 0 | 0 | 0 | 0 |
| ITGAV | P06756-3 | 249719.83 | 34338.566 | 343983.5 | 335636.214 | 235103.01 |
| ITGAV | P06756-2 | 0 | 0 | 0 | 0 | 0 |
| ITGB1 | P05556 | 480656.88 | 289403.25 | 433046.2 | 664489.56 | 513253.22 |
| ITGB1 | P05556-2 | 0 | 78230.78 | 85331.19 | 73284.38 | 70431.95 |
| ITGB1BP2 | Q9UKP3-2 | 0 | 0 | 0 | 137234.12 | 117932.89 |
| ITGB2 | P05107 | 0 | 0 | 0 | 0 | 0 |
| ITGB3 | P05106-2 | 0 | 0 | 0 | 0 | 0 |
| ITGB3BP | Q13352-2 | 0 | 0 | 0 | 0 | 0 |
| ITGB5 | P18084 | 0 | 0 | 0 | 0 | 0 |
| ITGB7 | P26010 | 0 | 0 | 0 | 0 | 0 |
| ITIH1 | P19827 | 229758.81 | 612527.25 | 373676.112 | 1046818.609 | 782512.71 |
| ITIH2 | P19823 | 1030514.2 | 494315.098 | 686786.417 | 1159143.98 | 934722.4 |
| ITIH3 | Q06033-2 | 0 | 0 | 0 | 0 | 0 |
| ITIH4 | Q14624 | 0 | 0 | 0 | 91324.88 | 0 |
| ITIH4 | Q14624-2 | 0 | 0 | 0 | 0 | 0 |
| ITIH5 | Q86UX2-2 | 0 | 0 | 0 | 0 | 41091.195 |
| ITM2B | Q9Y287-2 | 0 | 0 | 0 | 0 | 0 |
| ITM2B | Q9Y287 | 0 | 0 | 0 | 0 | 0 |
| ITM2C | Q9NQX7-2 | 0 | 0 | 0 | 0 | 0 |
| ITPA | Q9BY32 | 312137.12 | 249243.75 | 279064.22 | 241763.55 | 107675.39 |
| ITPA | Q9BY32-2 | 0 | 0 | 0 | 0 | 0 |
| ITPK1 | Q13572-2 | 0 | 0 | 0 | 0 | 0 |
| ITPKA | P23677 | 0 | 0 | 0 | 0 | 0 |
| ITPR1 | Q14643-2 | 0 | 24089.764 | 25475.27 | 0 | 0 |
| ITPR2 | Q14571 | 0 | 0 | 0 | 0 | 0 |
| ITPR3 | Q14573 | 0 | 24694.354 | 60376.863 | 25627.95 | 24964.83 |
| ITPRIP | Q8IWB1 | 0 | 0 | 0 | 0 | 0 |
| ITSN1 | Q15811-10 | 52661.99 | 55005.832 | 42856.63 | 38218.324 | 0 |

| Gene | ID | s1_16 | s2_21 | s2_22 | s2_23 | s3_31 |
|---|---|---|---|---|---|---|
| IVD | P26440 | 150794.23 | 435785.3 | 151461.17 | 119042.19 | 103843.16 |
| IVD | P26440-2 | 0 | 0 | 0 | 0 | 0 |
| IVL | P07476 | 0 | 0 | 0 | 0 | 0 |
| IWS1 | Q96ST2 | 0 | 0 | 69309.445 | 0 | 55858.848 |
| IWS1 | Q96ST2-2 | 0 | 0 | 0 | 0 | 0 |
| JAGN1 | Q8N5M9 | 0 | 0 | 0 | 0 | 0 |
| JAM3 | Q9BX67-2 | 0 | 284309.22 | 186715.67 | 144065.2 | 305246.483 |
| JCAD | Q9P266 | 0 | 0 | 0 | 0 | 0 |
| JCHAIN | P01591 | 0 | 0 | 0 | 0 | 0 |
| JMJD6 | Q6NYC1-2 | 0 | 0 | 0 | 0 | 0 |
| JPH1 | Q9HDC5 | 0 | 0 | 0 | 0 | 0 |
| JPH2 | Q9BR39 | 0 | 0 | 0 | 29230.693 | 0 |
| JPT1 | Q9UK76 | 0 | 0 | 0 | 0 | 0 |
| JPT2 | Q9H910-3 | 0 | 0 | 0 | 0 | 0 |
| JSRP1 | Q96MG2 | 0 | 0 | 45728.254 | 0 | 0 |
| JUN | P05412 | 0 | 0 | 0 | 0 | 0 |
| JUND | P17535 | 46276.22 | 0 | 0 | 41018.543 | 0 |
| JUP | P14923 | 335114.214 | 228951.026 | 202995.045 | 254470.82 | 259104.858 |
| KANK1 | Q14678-2 | 0 | 0 | 0 | 0 | 0 |
| KANK2 | Q63ZY3-2 | 0 | 0 | 108973.33 | 206770.45 | 121444.836 |
| KANK2 | Q63ZY3-3 | 0 | 54611.152 | 0 | 90197.56 | 94089.69 |
| KANK4 | Q5T7N3 | 0 | 0 | 0 | 0 | 0 |
| KANSL1 | Q7Z3B3 | 0 | 0 | 0 | 0 | 0 |
| KARS1 | Q15046 | 332729.28 | 271459.03 | 326733.97 | 345661.6 | 276732.4 |
| KARS1 | Q15046-2 | 0 | 0 | 0 | 0 | 0 |
| KAT7 | O95251-5 | 0 | 0 | 49382.043 | 0 | 0 |
| KAT7 | O95251-2 | 0 | 0 | 0 | 0 | 0 |
| KAT8 | Q9H7Z6-2 | 0 | 0 | 0 | 0 | 0 |
| KBTBD11 | O94819 | 0 | 0 | 0 | 0 | 0 |
| KCMF1 | Q9P0J7 | 0 | 0 | 0 | 0 | 35636.383 |
| KCNIP3 | Q9Y2W7-2 | 0 | 0 | 0 | 0 | 0 |
| KCNJ11 | Q14654-2 | 0 | 0 | 0 | 0 | 0 |
| KCNMA1 | Q12791-2 | 0 | 0 | 0 | 0 | 0 |
| KCNQ1 | P51787-2 | 0 | 0 | 0 | 0 | 0 |
| KCT2 | Q8NC54 | 0 | 0 | 0 | 0 | 0 |
| KCTD1 | Q719H9 | 0 | 0 | 0 | 0 | 0 |
| KCTD12 | Q96CX2 | 2047381.828 | 2537746.55 | 4897147.59 | 2438602.32 | 1649048.76 |
| KCTD15 | Q96SI1 | 0 | 0 | 0 | 0 | 0 |
| KDELR1 | P24390 | 0 | 242865.92 | 561633.49 | 234954.34 | 193801.33 |
| KDELR1 | P24390-2 | 0 | 0 | 0 | 0 | 0 |
| KDELR2 | P33947 | 0 | 0 | 0 | 0 | 0 |
| KDM1A | O60341-2 | 147962.58 | 301331.7 | 167481.42 | 81441.984 | 0 |
| KDM1A | O60341 | 49293.21 | 94370.08 | 0 | 61238.547 | 66367.43 |

| Gene | ID | s1_16 | s2_21 | s2_22 | s2_23 | s3_31 |
|---|---|---|---|---|---|---|
| KDM3B | Q7LBC6 | 310776.359 | 0 | 117099.85 | 50063.195 | 0 |
| KDSR | Q06136 | 0 | 0 | 0 | 0 | 0 |
| KERA | O60938 | 0 | 0 | 111889.664 | 644208.35 | 546937.14 |
| KHDRBS1 | Q07666 | 1206703.04 | 192832.146 | 707450.03 | 884945.744 | 933431.26 |
| KHDRBS3 | O75525-2 | 0 | 0 | 0 | 0 | 0 |
| KHNYN | O15037 | 0 | 0 | 0 | 0 | 0 |
| KHSRP | Q92945 | 877259.03 | 1292859.69 | 1750327.11 | 575029.855 | 183356.7 |
| KIAA0100 | Q14667-2 | 0 | 0 | 0 | 0 | 0 |
| KIAA1217 | Q5T5P2-10 | 0 | 333547.47 | 0 | 0 | 0 |
| KIAA1671 | Q9BY89 | 0 | 0 | 0 | 0 | 0 |
| KIAA2013 | Q8IYS2-2 | 0 | 0 | 0 | 0 | 0 |
| KIDINS220 | Q9ULH0-3 | 0 | 0 | 0 | 0 | 0 |
| KIF11 | P52732 | 0 | 0 | 0 | 0 | 0 |
| KIF15 | Q9NS87-4 | 0 | 0 | 0 | 0 | 0 |
| KIF1B | O60333-2 | 0 | 0 | 0 | 0 | 0 |
| KIF20A | O95235 | 0 | 0 | 0 | 0 | 0 |
| KIF20A | O95235-2 | 0 | 0 | 0 | 0 | 0 |
| KIF20B | Q96Q89-3 | 0 | 0 | 0 | 0 | 0 |
| KIF20B | Q96Q89-2 | 0 | 0 | 0 | 0 | 0 |
| KIF23 | Q02241-2 | 0 | 0 | 0 | 0 | 0 |
| KIF2A | O00139-1 | 0 | 0 | 0 | 0 | 0 |
| KIF3B | O15066 | 0 | 0 | 0 | 0 | 0 |
| KIF4A | O95239 | 0 | 0 | 0 | 0 | 0 |
| KIF5B | P33176 | 301520.22 | 569888.97 | 498801.9 | 482986.29 | 362877.29 |
| KIF5C | O60282 | 394614.75 | 240522.8 | 251665.11 | 535636.8 | 306307.75 |
| KIFBP | Q96EK5 | 0 | 0 | 96106.29 | 0 | 0 |
| KIN | O60870-2 | 0 | 0 | 0 | 0 | 0 |
| KIRREL1 | Q96J84-2 | 0 | 28541.924 | 38294.26 | 0 | 0 |
| KLC1 | Q07866-10 | 282654.695 | 298798.748 | 286772.12 | 236983.26 | 144126.75 |
| KLC1 | Q07866-3 | 246255.98 | 239139.64 | 281934.8 | 188549.55 | 144148.53 |
| KLC1 | Q07866-6 | 246255.98 | 239139.64 | 281934.8 | 188549.55 | 144148.53 |
| KLC4 | Q9NSK0-3 | 238135.473 | 367568.75 | 135376.73 | 0 | 0 |
| KLHDC8B | Q8IXV7 | 0 | 0 | 0 | 0 | 0 |
| KLHL31 | Q9H511 | 0 | 0 | 0 | 0 | 0 |
| KLHL40 | Q2TBA0 | 0 | 36739.88 | 99740.74 | 291629.24 | 339342.405 |
| KLHL41 | O60662-2 | 0 | 120891.71 | 280442.72 | 606666.3 | 832489.2 |
| KLHL41 | O60662 | 34593.22 | 199465.064 | 251636.25 | 372348.37 | 496248.09 |
| KMT2A | Q03164-2 | 0 | 0 | 0 | 0 | 0 |
| KMT2C | Q8NEZ4-2 | 0 | 0 | 0 | 0 | 0 |
| KNG1 | P01042-2 | 0 | 0 | 65472.824 | 300298.6 | 71653.88 |
| KNOP1 | Q1ED39 | 0 | 0 | 0 | 0 | 0 |
| KNTC1 | P50748 | 0 | 0 | 0 | 0 | 0 |
| KPNA1 | P52294 | 167564.23 | 0 | 161010.67 | 214521.95 | 179442.2 |

| Gene | ID | s1_16 | s2_21 | s2_22 | s2_23 | s3_31 |
|---|---|---|---|---|---|---|
| KPNA2 | P52292 | 0 | 0 | 100183.12 | 0 | 0 |
| KPNA3 | O00505 | 0 | 170512.55 | 120788.7 | 145214.67 | 0 |
| KPNA4 | O00629 | 353293.846 | 0 | 330872.25 | 486796.38 | 396763.44 |
| KPNA6 | O60684 | 166225.55 | 1153034.5 | 171348.73 | 203490.08 | 178008.62 |
| KPNB1 | Q14974 | 893619.171 | 441770.96 | 632775.368 | 796600.376 | 596321.75 |
| KPNB1 | Q14974-2 | 0 | 0 | 0 | 0 | 0 |
| KPRP | Q5T749 | 0 | 0 | 27644.002 | 0 | 0 |
| KPTN | Q9Y664 | 0 | 0 | 0 | 0 | 0 |
| KRAS | P01116-2 | 197918.77 | 330302.8 | 197222.98 | 243591.22 | 323070.03 |
| KRI1 | Q8N9T8 | 0 | 0 | 0 | 0 | 0 |
| KRR1 | Q13601-2 | 0 | 0 | 0 | 0 | 0 |
| KRT1 | P04264 | 19626452.1 | 6305836.12 | 6368832.54 | 3636807.89 | 5122481.47 |
| KRT10 | P13645 | 8808317.94 | 2145220.38 | 2067246.28 | 2398614.476 | 2681733.64 |
| KRT13 | P13646-3 | 528679.06 | 529366.1 | 489752.775 | 242887.166 | 164977.876 |
| KRT13 | P13646 | 502298.53 | 54332.684 | 72578.92 | 320842.53 | 243050.48 |
| KRT14 | P02533 | 2269354.22 | 722394.35 | 293997.2 | 500396.79 | 885053.032 |
| KRT15 | O77727 | 420556.47 | 663500.7 | 569228.9 | 288737.72 | 104646.24 |
| KRT15 | P19012 | 456535.16 | 427832.692 | 338678.28 | 232926.72 | 446487.513 |
| KRT16 | P08779 | 1155412.158 | 330025.905 | 202844.468 | 329881.941 | 375699.765 |
| KRT17 | Q04695 | 500480.38 | 810626.25 | 232094.46 | 426622.216 | 1362796.66 |
| KRT18 | P05783 | 40926.203 | 95932.195 | 132631.1 | 169086.77 | 165108.8 |
| KRT19 | P08727 | 336270.88 | 1023839.46 | 659942.14 | 737815.25 | 1057328.15 |
| KRT2 | P35908 | 12038197.62 | 1637633.06 | 2143478.93 | 2459709.17 | 3049929.77 |
| KRT23 | Q9C075-2 | 0 | 0 | 0 | 0 | 0 |
| KRT23 | Q9C075 | 0 | 0 | 0 | 0 | 0 |
| KRT3 | P12035 | 6402745.78 | 1198137.1 | 774419.25 | 1420324.3 | 3792364.8 |
| KRT31 | Q15323 | 146514.94 | 177818.22 | 0 | 0 | 0 |
| KRT32 | Q14532 | 0 | 0 | 0 | 0 | 0 |
| KRT33A | O76009 | 60156.61 | 67967.76 | 0 | 0 | 0 |
| KRT33B | Q14525 | 0 | 67967.76 | 0 | 0 | 0 |
| KRT34 | O76011 | 0 | 71892.54 | 0 | 0 | 0 |
| KRT35 | Q92764 | 0 | 0 | 0 | 0 | 0 |
| KRT36 | O76013 | 0 | 0 | 0 | 0 | 0 |
| KRT4 | P19013 | 23961955.12 | 1703632.71 | 1815511.07 | 1185305.6 | 2674999.1 |
| KRT5 | P13647 | 8266038.9 | 845284.034 | 1445867.44 | 2205692.64 | 4717495.66 |
| KRT6A | P02538 | 7708433.57 | 867300.184 | 1386276.28 | 2297627.2 | 4747188.14 |
| KRT6B | P04259 | 8641326.06 | 1001954.51 | 1492928.8 | 2240908.21 | 4085575.34 |
| KRT6C | P48668 | 7291732.6 | 645715.234 | 1015530.53 | 1679013.2 | 2941933.04 |
| KRT7 | P08729 | 429186.8 | 259893.62 | 310222.03 | 1051140.6 | 403246.1 |
| KRT71 | Q3SY84 | 0 | 0 | 0 | 0 | 0 |
| KRT72 | Q14CN4-2 | 0 | 0 | 0 | 0 | 0 |
| KRT73 | Q86Y46 | 0 | 548375.2 | 0 | 0 | 0 |
| KRT76 | Q01546 | 6010819 | 1563101.5 | 777173 | 881950.5 | 2000974 |

| Gene | ID | s1_16 | s2_21 | s2_22 | s2_23 | s3_31 |
| --- | --- | --- | --- | --- | --- | --- |
| KRT77 | Q7Z794 | 1950728.25 | 5875954.5 | 4406920.5 | 507105 | 32146.48 |
| KRT78 | Q8N1N4 | 878776.93 | 344276.88 | 123671.65 | 0 | 184932.77 |
| KRT79 | Q5XKE5 | 12813732 | 463392.53 | 1471322.8 | 1741758.1 | 2947589 |
| KRT8 | P05787-2 | 24201174.46 | 2143598.08 | 2987262.73 | 1426555.87 | 7006588.64 |
| KRT80 | Q6KB66-2 | 0 | 0 | 0 | 0 | 0 |
| KRT81 | Q14533 | 0 | 128401.51 | 0 | 0 | 0 |
| KRT82 | Q9NSB4 | 0 | 0 | 0 | 0 | 0 |
| KRT83 | P78385 | 0 | 128401.51 | 0 | 0 | 0 |
| KRT84 | Q9NSB2 | 547662.75 | 0 | 0 | 0 | 0 |
| KRT85 | P78386 | 0 | 112424.445 | 0 | 0 | 0 |
| KRT86 | O43790 | 0 | 112424.445 | 0 | 0 | 0 |
| KRT9 | P35527 | 9847252.78 | 724725.338 | 1378956.684 | 2115766.93 | 4192544.13 |
| KRTCAP2 | Q8N6L1-2 | 0 | 0 | 0 | 0 | 0 |
| KTN1 | Q86UP2-2 | 282730.639 | 132241.371 | 249548.67 | 255049.36 | 189438.326 |
| KYAT3 | Q6YP21-3 | 0 | 0 | 64494.71 | 149963.52 | 104710.18 |
| L1CAM | P32004-2 | 0 | 0 | 104482.08 | 144497.11 | 95322.28 |
| L1TD1 | Q5T7N2 | 0 | 0 | 0 | 0 | 0 |
| L2HGDH | Q9H9P8 | 0 | 0 | 0 | 0 | 0 |
| L3HYPDH | Q96EM0 | 0 | 0 | 0 | 65406.297 | 0 |
| L3MBTL3 | Q96JM7-2 | 0 | 0 | 0 | 0 | 0 |
| LACTB | P83111 | 0 | 0 | 0 | 0 | 0 |
| LACTB | P83111-2 | 0 | 0 | 0 | 0 | 0 |
| LACTB2 | Q53H82 | 0 | 0 | 0 | 0 | 0 |
| LAMA1 | P25391 | 0 | 0 | 0 | 0 | 0 |
| LAMA2 | P24043 | 0 | 0 | 0 | 94421.137 | 116811.73 |
| LAMA4 | Q16363-2 | 0 | 103415.431 | 230923.89 | 377803.343 | 426510.9 |
| LAMA5 | O15230 | 0 | 0 | 0 | 38733.69 | 65222.234 |
| LAMB1 | P07942 | 84201.66 | 633742.68 | 612513.188 | 657817.07 | 544155 |
| LAMB2 | P55268 | 34781.37 | 49216.35 | 131765.98 | 251272.25 | 236879.534 |
| LAMC1 | P11047 | 269347.25 | 412442.674 | 472977.223 | 487488.93 | 496661.36 |
| LAMP1 | P11279 | 457329.8 | 157214.84 | 292778.75 | 300310.22 | 384751.8 |
| LAMP1 | P11279-2 | 0 | 0 | 0 | 0 | 0 |
| LAMP2 | P13473-2 | 0 | 73197.2 | 470637.2 | 456267.06 | 554595.5 |
| LAMTOR1 | Q6IAA8 | 0 | 0 | 0 | 0 | 0 |
| LAMTOR2 | Q9Y2Q5 | 230018.05 | 0 | 139777.16 | 256707.84 | 285316.75 |
| LAMTOR2 | Q9Y2Q5-2 | 0 | 0 | 0 | 0 | 0 |
| LAMTOR3 | Q9UHA4 | 0 | 0 | 0 | 0 | 0 |
| LAMTOR4 | Q0VGL1 | 0 | 0 | 0 | 0 | 0 |
| LAMTOR5 | O43504 | 0 | 0 | 0 | 0 | 0 |
| LANCL1 | O43813 | 401371.62 | 498245.66 | 289860.7 | 431561.75 | 332623.62 |
| LANCL2 | Q9NS86 | 0 | 0 | 77119.96 | 106687.38 | 90207.94 |
| LAP3 | P28838-2 | 224640.45 | 167819.36 | 384253.38 | 211346.55 | 213436.1 |
| LAP3 | P28838 | 788221.3 | 0 | 0 | 0 | 0 |

| Gene | ID | s1_16 | s2_21 | s2_22 | s2_23 | s3_31 |
|---|---|---|---|---|---|---|
| LARP1 | Q6PKG0 | 51731.469 | 0 | 180263.75 | 219102.243 | 214795.507 |
| LARP4 | Q71RC2-4 | 0 | 0 | 0 | 0 | 0 |
| LARP4B | Q92615 | 0 | 0 | 0 | 0 | 0 |
| LARP6 | Q9BRS8-2 | 0 | 0 | 0 | 0 | 0 |
| LARP7 | Q4G0J3-3 | 43853.273 | 0 | 0 | 0 | 0 |
| LARS1 | Q9P2J5 | 283213.25 | 178736.6 | 365411.06 | 365727.1 | 254691.72 |
| LARS1 | Q9P2J5-2 | 0 | 0 | 0 | 60104.773 | 0 |
| LAS1L | Q9Y4W2-2 | 0 | 0 | 0 | 0 | 0 |
| LASP1 | Q14847 | 369056.63 | 1152620.6 | 1360677.8 | 401043.53 | 0 |
| LBH | Q53QV2 | 0 | 0 | 0 | 0 | 0 |
| LBR | Q14739 | 0 | 0 | 154994.98 | 90709.055 | 0 |
| LCMT1 | Q9UIC8-2 | 0 | 0 | 238898.16 | 0 | 0 |
| LCN1 | P31025 | 0 | 0 | 0 | 0 | 0 |
| LCN2 | P80188 | 0 | 0 | 0 | 0 | 0 |
| LCP1 | P13796 | 0 | 611935.44 | 268277.47 | 300694.47 | 258332.61 |
| LDAH | Q9H6V9-2 | 0 | 0 | 0 | 0 | 0 |
| LDB1 | Q86U70-2 | 79806.84 | 72407.86 | 61345.863 | 74182.414 | 0 |
| LDB3 | O75112-2 | 138541.28 | 181921.34 | 774569.62 | 1331342.333 | 1398767.594 |
| LDB3 | O75112-6 | 147457.25 | 148125.56 | 654376.74 | 1196400.04 | 1250213.4 |
| LDB3 | O75112-4 | 0 | 0 | 0 | 52607.875 | 56976.637 |
| LDHA | P00338 | 1008002.062 | 2146352.56 | 990450.44 | 1105029 | 787490.75 |
| LDHB | P07195 | 2708675.4 | 2113862.786 | 1836028.4 | 2358470.98 | 1623311.83 |
| LDHD | Q86WU2-2 | 0 | 0 | 0 | 0 | 0 |
| LEF1 | Q9UJU2-5 | 0 | 0 | 0 | 0 | 0 |
| LEMD2 | Q8NC56 | 0 | 41346.246 | 66028.586 | 52313.46 | 56831.445 |
| LEMD3 | Q9Y2U8 | 127963.475 | 64429.52 | 49429.72 | 43301.055 | 45644.81 |
| LENG8 | Q96PV6 | 0 | 0 | 0 | 0 | 0 |
| LEO1 | Q8WVC0-2 | 0 | 0 | 0 | 0 | 0 |
| LETM1 | O95202 | 162002.39 | 44557.293 | 90981.664 | 133572.36 | 104218.25 |
| LGALS1 | P09382 | 5417108.49 | 9485836.86 | 11731690.31 | 11495396.86 | 6049690.46 |
| LGALS3 | P17931 | 0 | 469901.706 | 335684.72 | 80831.516 | 70494.78 |
| LGALS3BP | Q08380 | 0 | 0 | 0 | 0 | 0 |
| LGALS7 | P47929 | 115705.74 | 0 | 0 | 0 | 371848.86 |
| LGALS9 | O00182-2 | 0 | 0 | 0 | 0 | 0 |
| LGALSL | Q3ZCW2 | 0 | 0 | 109524.16 | 0 | 0 |
| LGMN | Q99538-2 | 0 | 229615.3 | 249464.83 | 0 | 0 |
| LGR4 | Q9BXB1-2 | 0 | 0 | 0 | 0 | 0 |
| LHPP | Q9H008 | 0 | 0 | 92847.77 | 114105.2 | 88275.33 |
| LHPP | Q9H008-2 | 0 | 0 | 0 | 0 | 0 |
| LHX9 | Q9NQ69-2 | 0 | 0 | 0 | 0 | 0 |
| LIG1 | P18858-2 | 0 | 0 | 0 | 0 | 0 |
| LIG3 | P49916-3 | 297708.212 | 37084.203 | 343555.4 | 0 | 0 |
| LIMA1 | Q9UHB6-2 | 25339.008 | 253709.12 | 249190.94 | 240624.03 | 209225.19 |

| Gene | ID | s1_16 | s2_21 | s2_22 | s2_23 | s3_31 |
| --- | --- | --- | --- | --- | --- | --- |
| LIMCH1 | Q9UPQ0-10 | 0 | 0 | 0 | 38232.07 | 37489.1 |
| LIMCH1 | Q9UPQ0-3 | 0 | 0 | 0 | 50419.566 | 36639.434 |
| LIMD1 | Q9UGP4 | 0 | 0 | 0 | 0 | 38619.45 |
| LIMD2 | Q9BT23 | 0 | 0 | 0 | 0 | 0 |
| LIMS1 | P48059-2 | 58134.336 | 374264.5 | 147801.61 | 235962.56 | 0 |
| LIN7C | Q9NUP9 | 0 | 198874 | 128169.96 | 0 | 0 |
| LINC01465 | Q8N7H1 | 0 | 0 | 0 | 0 | 0 |
| LINC02876 | F2Z3M2 | 0 | 0 | 0 | 0 | 0 |
| LIPE | Q05469-2 | 0 | 0 | 0 | 0 | 0 |
| LLGL1 | Q15334 | 127439.47 | 0 | 0 | 0 | 0 |
| LMAN1 | P49257 | 43402.06 | 456295.158 | 393239.724 | 279780.671 | 70516.82 |
| LMAN2 | Q12907 | 350775.8 | 818917.04 | 557273.15 | 662753.34 | 550566.76 |
| LMAN2L | Q9H0V9-2 | 0 | 73404.82 | 224354.41 | 227950.2 | 186518.208 |
| LMCD1 | Q9NZU5 | 256283.205 | 349707.06 | 314756.34 | 191519.52 | 0 |
| LMCD1 | Q9NZU5-2 | 0 | 0 | 0 | 0 | 0 |
| LMF1 | Q96S06-2 | 0 | 0 | 0 | 0 | 0 |
| LMF2 | Q9BU23-2 | 0 | 0 | 81902.86 | 0 | 0 |
| LMNA | P02545 | 482501.175 | 1733521.827 | 2153749.31 | 1466418.664 | 922000.13 |
| LMNA | P02545-2 | 477426.59 | 1735887.35 | 1997496.84 | 1378367.66 | 855512.24 |
| LMNB1 | P20700 | 4163436.58 | 1066281.825 | 1298572.665 | 1492231.894 | 1073552.773 |
| LMNB2 | Q03252 | 1508928.07 | 1270874.156 | 1427258.337 | 796183.09 | 590772.314 |
| LMO4 | P61968 | 0 | 0 | 0 | 0 | 0 |
| LMO7 | Q8WWI1-2 | 0 | 0 | 172330.34 | 0 | 0 |
| LMO7 | Q8WWI1 | 0 | 0 | 0 | 90880.4 | 100719.35 |
| LMOD1 | P29536-2 | 0 | 0 | 0 | 0 | 0 |
| LMOD2 | Q6P5Q4 | 0 | 0 | 0 | 0 | 0 |
| LMOD3 | Q0VAK6 | 0 | 0 | 78231.86 | 0 | 115900.875 |
| LMX1B | O60663-2 | 0 | 0 | 0 | 0 | 0 |
| LNPEP | Q9UIQ6 | 106292.875 | 0 | 0 | 0 | 0 |
| LNPEP | Q9UIQ6-2 | 0 | 0 | 0 | 0 | 0 |
| LNPK | Q9C0E8-2 | 0 | 0 | 0 | 0 | 0 |
| LONP1 | P36776-2 | 266729.318 | 227880.175 | 273645.6 | 316418.16 | 239061.45 |
| LONRF1 | Q17RB8-2 | 0 | 0 | 0 | 0 | 0 |
| LOX | P28300 | 0 | 0 | 0 | 119901.15 | 85693.26 |
| LOXL1 | Q08397 | 38967.816 | 0 | 74408.086 | 78428.664 | 59770.598 |
| LOXL2 | Q9Y4K0 | 0 | 0 | 0 | 0 | 0 |
| LOXL3 | P58215 | 0 | 0 | 0 | 0 | 0 |
| LOXL4 | Q96JB6 | 0 | 0 | 0 | 0 | 0 |
| LPCAT1 | Q8NF37 | 0 | 0 | 116851.18 | 0 | 0 |
| LPCAT2 | Q7L5N7-2 | 0 | 0 | 0 | 0 | 0 |
| LPCAT2 | Q7L5N7 | 0 | 0 | 0 | 0 | 0 |
| LPCAT3 | Q6P1A2-2 | 0 | 0 | 0 | 0 | 0 |
| LPCAT3 | Q6P1A2 | 0 | 29165.102 | 44555.633 | 0 | 0 |

| Gene | ID | s1_16 | s2_21 | s2_22 | s2_23 | s3_31 |
|---|---|---|---|---|---|---|
| LPGAT1 | Q92604 | 0 | 0 | 0 | 0 | 0 |
| LPP | Q93052 | 65309.227 | 0 | 39861.176 | 34650.914 | 0 |
| LRBA | P50851-2 | 0 | 0 | 0 | 0 | 0 |
| LRG1 | P02750 | 0 | 0 | 0 | 0 | 0 |
| LRIG1 | Q96JA1-2 | 0 | 0 | 0 | 0 | 0 |
| LRP1 | Q07954 | 704611.46 | 781923.126 | 830592.806 | 831543.747 | 590236.275 |
| LRPAP1 | P30533 | 0 | 157433.23 | 48857.258 | 0 | 0 |
| LRPPRC | P42704 | 271372.34 | 160798.12 | 254919.55 | 267547.34 | 238002.05 |
| LRRC17 | Q8N6Y2-2 | 0 | 0 | 0 | 0 | 0 |
| LRRC2 | Q9BYS8 | 0 | 0 | 0 | 0 | 0 |
| LRRC20 | Q8TCA0 | 0 | 0 | 0 | 0 | 0 |
| LRRC39 | Q96DD0-2 | 0 | 0 | 0 | 0 | 0 |
| LRRC40 | Q9H9A6 | 248058.89 | 0 | 170680.61 | 244058.72 | 191005.44 |
| LRRC41 | Q15345-3 | 0 | 0 | 0 | 0 | 0 |
| LRRC47 | Q8N1G4 | 432248.606 | 310320.34 | 335998.12 | 223109.39 | 134275.92 |
| LRRC4B | Q9NT99 | 0 | 0 | 0 | 0 | 0 |
| LRRC57 | Q8N9N7 | 0 | 0 | 0 | 0 | 0 |
| LRRC59 | Q96AG4 | 725153.021 | 1764444.515 | 1512789.956 | 1013642.787 | 555031.3 |
| LRRC75B | Q2VPJ9-2 | 0 | 0 | 0 | 0 | 0 |
| LRRC8D | Q7L1W4 | 0 | 0 | 0 | 0 | 0 |
| LRRFIP1 | Q32MZ4-2 | 0 | 0 | 94711.23 | 81896.58 | 119644.625 |
| LRRFIP1 | Q32MZ4-4 | 0 | 0 | 94711.23 | 81896.58 | 119644.625 |
| LRRFIP2 | Q9Y608-2 | 0 | 0 | 0 | 0 | 0 |
| LRRN1 | Q6UXK5 | 0 | 0 | 0 | 0 | 0 |
| LRRN4CL | Q8ND94 | 0 | 0 | 0 | 0 | 0 |
| LRSAM1 | Q6UWE0-3 | 0 | 0 | 72077.41 | 0 | 0 |
| LRWD1 | Q9UFC0 | 0 | 0 | 55084.98 | 0 | 0 |
| LSAMP | Q13449 | 203063.64 | 0 | 217018.42 | 225038.72 | 44841.23 |
| LSM1 | O15116 | 305944.4 | 0 | 179574.52 | 149834.86 | 114204.336 |
| LSM12 | Q3MHD2-2 | 324606.3 | 0 | 184525.9 | 140661.55 | 125847.164 |
| LSM14A | Q8ND56-2 | 143355.36 | 0 | 505834.2 | 0 | 0 |
| LSM14B | Q9BX40 | 333155.61 | 0 | 261017.89 | 187118.48 | 171734 |
| LSM14B | Q9BX40-2 | 333155.61 | 0 | 261017.89 | 187118.48 | 171734 |
| LSM2 | Q9Y333 | 1323647 | 0 | 979424 | 770853.9 | 338055.94 |
| LSM3 | P62310 | 703070.49 | 0 | 388954.94 | 204287.78 | 0 |
| LSM4 | Q9Y4Z0 | 0 | 0 | 146738.03 | 107655.664 | 0 |
| LSM5 | Q9Y4Y9 | 3030140 | 156204.45 | 1486172.2 | 1121616.6 | 989034.25 |
| LSM6 | P62312 | 0 | 0 | 0 | 0 | 0 |
| LSM7 | Q9UK45 | 310224.88 | 0 | 122830.3 | 255721.75 | 161258.28 |
| LSM8 | O95777 | 1134224.176 | 120319.125 | 678295.7 | 605535.7 | 503709.16 |
| LSP1 | P33241-2 | 0 | 0 | 0 | 0 | 0 |
| LSS | P48449-3 | 0 | 147303.72 | 276399.25 | 0 | 0 |
| LSS | P48449-2 | 0 | 0 | 0 | 0 | 0 |

| Gene | ID | s1_16 | s2_21 | s2_22 | s2_23 | s3_31 |
|---|---|---|---|---|---|---|
| LTA4H | P09960 | 712554.7 | 149005.66 | 875963.7 | 755351.3 | 284607.53 |
| LTA4H | P09960-2 | 0 | 0 | 0 | 0 | 0 |
| LTBP1 | Q14766-2 | 0 | 0 | 0 | 0 | 0 |
| LTBP1 | Q14766-4 | 37389.81 | 50651.324 | 57170.35 | 64660.832 | 0 |
| LTBP1 | Q14766 | 0 | 76128.62 | 133110.53 | 69098.04 | 33827.156 |
| LTBP2 | Q14767 | 0 | 0 | 0 | 0 | 0 |
| LTBP3 | Q9NS15-2 | 0 | 0 | 0 | 0 | 0 |
| LTBP4 | Q8N2S1-2 | 0 | 0 | 49782.572 | 60976.961 | 35600.56 |
| LTF | P02788 | 0 | 0 | 104283.88 | 1383259.8 | 66562.23 |
| LTN1 | O94822-3 | 0 | 0 | 0 | 0 | 0 |
| LTV1 | Q96GA3 | 0 | 0 | 0 | 0 | 0 |
| LUC7L | Q9NQ29-2 | 150011.98 | 316790.5 | 189797.78 | 0 | 0 |
| LUC7L2 | Q9Y383 | 595360.116 | 750369.75 | 903470.44 | 160442.4 | 0 |
| LUC7L3 | O95232 | 176527.106 | 160201.16 | 206399.08 | 138679.89 | 0 |
| LUM | P51884 | 952539.785 | 957721.427 | 2446798.684 | 4115293.484 | 5324516.1 |
| LUZP1 | Q86V48-2 | 0 | 0 | 0 | 0 | 0 |
| LXN | Q9BS40 | 0 | 373773.8 | 256853.47 | 0 | 0 |
| LYAR | Q9NX58 | 0 | 0 | 0 | 0 | 0 |
| LYPLA1 | O75608-2 | 0 | 0 | 99948.05 | 153065.86 | 98085.64 |
| LYPLA2 | O95372 | 221506 | 0 | 71863.78 | 169220.3 | 0 |
| LYPLAL1 | Q5VWZ2-2 | 0 | 0 | 0 | 0 | 0 |
| LYRM7 | Q5U5X0 | 0 | 0 | 0 | 0 | 0 |
| LYVE1 | Q9Y5Y7 | 0 | 0 | 0 | 0 | 0 |
| LYZ | P61626 | 0 | 0 | 85497.11 | 0 | 0 |
| LZIC | Q8WZA0-2 | 576256.8 | 286984.1 | 284801.66 | 450658 | 303354.22 |
| LZTFL1 | Q9NQ48 | 276801.9 | 0 | 206860.11 | 0 | 0 |
| LZTFL1 | Q9NQ48-2 | 0 | 0 | 0 | 0 | 0 |
| M6PR | P20645 | 0 | 0 | 406667.03 | 174003.2 | 0 |
| MAB21L2 | Q9Y586 | 0 | 0 | 0 | 0 | 0 |
| MACF1 | Q9UPN3 | 0 | 139705.371 | 120654.403 | 115547 | 162334.644 |
| MACF1 | Q9UPN3-3 | 0 | 104547.46 | 81283.164 | 68460.516 | 125675.64 |
| MACROD1 | Q9BQ69 | 246610.33 | 0 | 321734.03 | 215055.16 | 159207.42 |
| MACROH2A1 | O75367-2 | 2059240.64 | 202037.56 | 793993.5 | 704865.06 | 538338.2 |
| MACROH2A2 | Q9P0M6 | 1241124.125 | 105293.94 | 591739.6 | 480540.06 | 325991.3 |
| MAD1L1 | Q9Y6D9 | 0 | 0 | 0 | 0 | 0 |
| MAD1L1 | Q9Y6D9-3 | 45319.117 | 0 | 0 | 0 | 0 |
| MAD2L1 | Q13257 | 0 | 0 | 0 | 0 | 0 |
| MAF1 | Q9H063 | 0 | 0 | 0 | 0 | 0 |
| MAGED1 | Q9Y5V3-2 | 0 | 0 | 0 | 0 | 0 |
| MAGED2 | Q9UNF1 | 208100.2 | 407324.78 | 154494.95 | 166751.34 | 81757.984 |
| MAGED2 | Q9UNF1-2 | 104941.53 | 69175.99 | 0 | 0 | 0 |
| MAGI2 | Q86UL8-2 | 0 | 0 | 0 | 0 | 0 |
| MAGOH | P61326-2 | 0 | 0 | 0 | 0 | 0 |

| Gene | ID | s1_16 | s2_21 | s2_22 | s2_23 | s3_31 |
|---|---|---|---|---|---|---|
| MAGOH | P61326 | 0 | 0 | 0 | 0 | 0 |
| MAGOHB | Q96A72 | 540367.06 | 81140.05 | 295505.66 | 394140.84 | 215827.5 |
| MAGT1 | Q9H0U3 | 0 | 0 | 0 | 0 | 0 |
| MAIP1 | Q8WWC4 | 0 | 0 | 0 | 0 | 0 |
| MAK16 | Q9BXY0 | 0 | 0 | 0 | 0 | 0 |
| MAN1A1 | P33908 | 0 | 0 | 0 | 0 | 0 |
| MAN1A2 | O60476 | 0 | 30764.527 | 38966.75 | 29409.55 | 17422.727 |
| MAN1B1 | Q9UKM7 | 0 | 0 | 26604.178 | 10209.566 | 0 |
| MAN2A1 | Q16706 | 0 | 0 | 0 | 0 | 0 |
| MAN2B1 | O00754-2 | 155697.53 | 0 | 177621.8 | 177930.06 | 134285.55 |
| MAN2C1 | Q9NTJ4-2 | 0 | 0 | 0 | 0 | 0 |
| MANF | P55145 | 108131.9 | 0 | 56420.543 | 78946.28 | 0 |
| MAOA | P21397 | 0 | 0 | 0 | 0 | 0 |
| MAOB | P27338 | 0 | 0 | 0 | 0 | 0 |
| MAP1A | P78559 | 419878.88 | 488882.53 | 225885.42 | 380867.29 | 441649.18 |
| MAP1B | P46821 | 535827.295 | 1186567.817 | 1053494.68 | 1091669.88 | 917753.77 |
| MAP1LC3A | Q9H492-2 | 0 | 0 | 0 | 0 | 0 |
| MAP1LC3B2 | A6NCE7 | 0 | 381749.9 | 341901.6 | 0 | 0 |
| MAP1S | Q66K74-2 | 145485.03 | 0 | 217459.08 | 307105.84 | 232680.04 |
| MAP2 | P11137-3 | 381588.97 | 0 | 0 | 0 | 0 |
| MAP2K1 | Q02750 | 628143.7 | 202964.67 | 820323.9 | 943131.9 | 1624705.8 |
| MAP2K1 | Q02750-2 | 0 | 0 | 0 | 0 | 0 |
| MAP2K2 | P36507 | 197415.6 | 213180.34 | 203577.28 | 209566.28 | 190231.12 |
| MAP2K3 | P46734-2 | 0 | 0 | 0 | 164585.5 | 138544.34 |
| MAP2K4 | P45985 | 183098.61 | 0 | 84268.35 | 164467.95 | 0 |
| MAP2K6 | P52564 | 212852.89 | 0 | 137587.3 | 0 | 0 |
| MAP2K6 | P52564-2 | 0 | 0 | 0 | 0 | 0 |
| MAP3K20 | Q9NYL2-2 | 0 | 0 | 0 | 0 | 0 |
| MAP3K5 | Q99683-2 | 0 | 0 | 0 | 0 | 0 |
| MAP3K7 | O43318-2 | 0 | 0 | 0 | 0 | 0 |
| MAP4 | P27816 | 476260.598 | 1030177.654 | 919561.755 | 952906.04 | 764954.41 |
| MAP4 | P27816-4 | 134712.5 | 1086354.1 | 260831.5 | 460618.908 | 454868.165 |
| MAP4 | P27816-5 | 251899.77 | 906298.2 | 643407.2 | 697619.6 | 612665.44 |
| MAP4 | P27816-6 | 28133.014 | 20920.594 | 0 | 37070.74 | 25214.037 |
| MAP4K4 | O95819-6 | 0 | 140505.9 | 86075.52 | 0 | 0 |
| MAP4K4 | O95819-3 | 156385.9 | 0 | 0 | 79296.59 | 85201 |
| MAP4K4 | O95819-4 | 0 | 0 | 0 | 0 | 0 |
| MAP4K5 | Q9Y4K4 | 0 | 0 | 0 | 0 | 0 |
| MAP7D1 | Q3KQU3 | 0 | 0 | 0 | 0 | 0 |
| MAP7D1 | Q3KQU3-2 | 12825.925 | 0 | 0 | 50797.285 | 62462.094 |
| MAPK1 | P28482 | 204510.02 | 365226.38 | 259444.83 | 217903.81 | 319683.62 |
| MAPK1 | P28482-2 | 0 | 0 | 0 | 0 | 0 |
| MAPK12 | P53778-2 | 0 | 0 | 0 | 0 | 0 |

| Gene | ID | s1_16 | s2_21 | s2_22 | s2_23 | s3_31 |
| --- | --- | --- | --- | --- | --- | --- |
| MAPK14 | Q16539 | 120056.07 | 0 | 65767.83 | 111767.64 | 114730.086 |
| MAPK1IP1L | Q8NDC0 | 0 | 0 | 0 | 0 | 0 |
| MAPK3 | P27361-3 | 0 | 202290.75 | 188944.02 | 210820.77 | 0 |
| MAPK3 | P27361-2 | 0 | 0 | 0 | 0 | 0 |
| MAPK7 | Q13164-2 | 0 | 0 | 0 | 0 | 0 |
| MAPK8 | P45983-2 | 0 | 0 | 0 | 0 | 0 |
| MAPK8IP3 | Q9UPT6 | 0 | 0 | 0 | 0 | 0 |
| MAPK9 | P45984-5 | 0 | 0 | 0 | 0 | 0 |
| MAPKAP1 | Q9BPZ7-2 | 0 | 0 | 0 | 0 | 0 |
| MAPKAPK2 | P49137-2 | 0 | 0 | 0 | 0 | 0 |
| MAPKAPK3 | Q16644 | 0 | 0 | 0 | 0 | 0 |
| MAPRE1 | Q15691 | 869302.56 | 1141336.6 | 930129.8 | 687158.44 | 424245.84 |
| MAPRE2 | Q15555 | 192177 | 0 | 114142.84 | 0 | 0 |
| MAPRE2 | Q15555-3 | 0 | 0 | 0 | 0 | 0 |
| MAPRE3 | Q9UPY8 | 0 | 164730.84 | 122954.33 | 0 | 0 |
| MAPT | P10636 | 0 | 0 | 187788.03 | 0 | 0 |
| MARCHF5 | Q9NX47 | 0 | 0 | 39058.133 | 35282.49 | 0 |
| MARCKS | P29966 | 450259.75 | 4188915.2 | 5238253 | 742309.2 | 76078.58 |
| MARCKSL1 | P49006 | 448040 | 219294.52 | 208645.33 | 66959.85 | 0 |
| MARK2 | Q7KZI7-13 | 0 | 0 | 0 | 0 | 0 |
| MARK3 | P27448-2 | 0 | 0 | 0 | 0 | 0 |
| MARS1 | P56192 | 160831.19 | 242019.07 | 306232.4 | 224833.5 | 122052.06 |
| MAT2A | P31153 | 525219.4 | 491209.62 | 378580.72 | 302439.6 | 159085.14 |
| MAT2A | P31153-2 | 0 | 0 | 0 | 0 | 0 |
| MAT2B | Q9NZL9 | 0 | 257729.8 | 167282.39 | 131724.03 | 0 |
| MAT2B | Q9NZL9-2 | 0 | 0 | 0 | 0 | 0 |
| MATN1 | P21941 | 258666.91 | 8677513.9 | 11329235.59 | 5295705.61 | 0 |
| MATN2 | O00339-3 | 0 | 0 | 0 | 78797.45 | 87998.85 |
| MATN3 | O15232 | 88019.71 | 2791945.62 | 2669335.57 | 1014776.603 | 0 |
| MATN4 | O95460-2 | 610501.57 | 1024231.08 | 1790598.43 | 1253961.898 | 0 |
| MATR3 | P43243 | 2126215.97 | 1779057.453 | 1725548.034 | 1262946.24 | 936347.3 |
| MAU2 | Q9Y6X3 | 0 | 0 | 0 | 0 | 0 |
| MAVS | Q7Z434-4 | 0 | 0 | 0 | 0 | 0 |
| MAVS | Q7Z434 | 0 | 28052.146 | 32301.31 | 32677.533 | 33657.53 |
| MAX | P61244-2 | 0 | 0 | 0 | 0 | 0 |
| MAZ | P56270-2 | 0 | 0 | 0 | 0 | 0 |
| MB | P02144 | 253288.392 | 1511524.2 | 337464.28 | 719888.25 | 453501.25 |
| MB | P68082 | 13638.819 | 0 | 0 | 0 | 0 |
| MBD1 | Q9UIS9-10 | 0 | 0 | 0 | 0 | 0 |
| MBD3 | O95983-2 | 35169.62 | 0 | 72738.48 | 0 | 0 |
| MBLAC2 | Q68D91-2 | 0 | 0 | 0 | 0 | 0 |
| MBNL1 | Q9NR56 | 0 | 0 | 55758.098 | 41043.13 | 45989.055 |
| MBNL1 | Q9NR56-2 | 0 | 0 | 48357.29 | 104842.38 | 42250.703 |

| Gene | ID | s1_16 | s2_21 | s2_22 | s2_23 | s3_31 |
|---|---|---|---|---|---|---|
| MBNL2 | Q5VZF2-2 | 0 | 0 | 0 | 0 | 0 |
| MBOAT7 | Q96N66-3 | 0 | 0 | 0 | 0 | 0 |
| MBTD1 | Q05BQ5-3 | 0 | 0 | 0 | 0 | 0 |
| MCAM | P43121 | 0 | 1695353.8 | 216129.33 | 473313.28 | 566186.4 |
| MCAT | Q8IVS2 | 0 | 0 | 0 | 0 | 0 |
| MCCC1 | Q96RQ3 | 139958.08 | 27638.463 | 56560.254 | 97105.2 | 0 |
| MCCC2 | Q9HCC0-2 | 115890.63 | 0 | 100896.49 | 106335.47 | 87574.3 |
| MCEE | Q96PE7 | 0 | 0 | 0 | 0 | 0 |
| MCFD2 | Q8NI22-2 | 0 | 0 | 0 | 0 | 0 |
| MCM2 | P49736 | 796567.4 | 176690.58 | 492333.06 | 735483.596 | 422795.97 |
| MCM3 | P25205-2 | 1256288.35 | 331816.393 | 676039.3 | 795132.298 | 371002.2 |
| MCM3AP | O60318-2 | 0 | 0 | 0 | 0 | 0 |
| MCM4 | P33991 | 1045793.885 | 173391.67 | 354124.56 | 515007.44 | 321030.06 |
| MCM5 | P33992 | 1243860.49 | 499421.34 | 521733.84 | 274939.2 | 144866.9 |
| MCM6 | Q14566 | 676744.491 | 311926.7 | 327616.66 | 261258.64 | 94653.35 |
| MCM7 | P33993 | 1342815.07 | 388927.39 | 810182.18 | 659679.55 | 170236.08 |
| MCMBP | Q9BTE3-2 | 0 | 0 | 110721.92 | 0 | 0 |
| MCRIP1 | C9JLW8 | 0 | 0 | 0 | 0 | 0 |
| MCTS1 | Q9ULC4-3 | 159179.16 | 453636.25 | 124408.47 | 156830.4 | 125679 |
| MCTS1 | Q9ULC4-2 | 0 | 0 | 0 | 0 | 0 |
| MCU | Q8NE86-3 | 0 | 42237.39 | 121524.534 | 78368.313 | 104542.437 |
| MDC1 | Q14676-2 | 149777.89 | 0 | 116602.86 | 0 | 0 |
| MDH1 | P40925-3 | 1067240.8 | 3951207.8 | 3321065.5 | 1300293.9 | 892273.7 |
| MDH1B | Q5I0G3-2 | 0 | 0 | 0 | 0 | 0 |
| MDH2 | P40926 | 6590770.256 | 6059287.766 | 10156699.16 | 5167870.62 | 2917911.5 |
| MDK | P21741 | 0 | 172134.66 | 84378.79 | 0 | 0 |
| MDN1 | Q9NU22 | 0 | 17058.873 | 34088.496 | 0 | 0 |
| MDP1 | Q86V88 | 0 | 0 | 0 | 0 | 0 |
| ME1 | P48163 | 0 | 0 | 0 | 0 | 0 |
| ME1 | P48163-2 | 0 | 0 | 0 | 0 | 0 |
| ME2 | P23368 | 320106.66 | 44591.336 | 199721.67 | 252957.48 | 194510.4 |
| ME2 | P23368-2 | 0 | 0 | 0 | 0 | 0 |
| ME3 | Q16798 | 0 | 0 | 0 | 0 | 0 |
| MEAF6 | Q9HAF1-2 | 282515.84 | 0 | 0 | 0 | 109681.766 |
| MEAK7 | Q6P9B6 | 196274.33 | 592833.44 | 482248.75 | 233708.47 | 89034.04 |
| MECOM | Q03112-3 | 0 | 0 | 0 | 0 | 0 |
| MECOM | Q03112-1 | 0 | 0 | 0 | 0 | 0 |
| MECP2 | P51608-2 | 36677.02 | 187469.8 | 194405.83 | 0 | 0 |
| MECR | Q9BV79-2 | 0 | 0 | 0 | 0 | 0 |
| MED1 | Q15648 | 31682.719 | 13670.364 | 0 | 0 | 0 |
| MED10 | Q9BTT4 | 0 | 0 | 0 | 0 | 0 |
| MED11 | Q9P086 | 0 | 0 | 0 | 0 | 0 |
| MED14 | O60244 | 0 | 0 | 0 | 0 | 0 |

| Gene | ID | s1_16 | s2_21 | s2_22 | s2_23 | s3_31 |
|---|---|---|---|---|---|---|
| MED16 | Q9Y2X0-2 | 0 | 0 | 0 | 0 | 0 |
| MED17 | Q9NVC6 | 0 | 0 | 0 | 0 | 0 |
| MED19 | A0JLT2-2 | 0 | 0 | 0 | 0 | 0 |
| MED20 | Q9H944-2 | 0 | 0 | 0 | 0 | 0 |
| MED22 | Q15528-2 | 0 | 0 | 0 | 0 | 0 |
| MED23 | Q9ULK4-3 | 0 | 31177.986 | 26779.32 | 24556.008 | 0 |
| MED24 | O75448-2 | 0 | 0 | 0 | 0 | 0 |
| MED28 | Q9H204 | 0 | 0 | 0 | 0 | 0 |
| MED4 | Q9NPJ6 | 228251.484 | 0 | 124050.3 | 42079.734 | 52773.586 |
| MED4 | Q9NPJ6-2 | 0 | 0 | 0 | 0 | 0 |
| MED8 | Q96G25-2 | 0 | 0 | 0 | 0 | 0 |
| MEF2A | Q02078-2 | 0 | 0 | 0 | 0 | 0 |
| MEGF6 | O75095-2 | 0 | 0 | 19833.037 | 12611.694 | 0 |
| MEIS1 | O00470 | 0 | 0 | 0 | 0 | 0 |
| MELTF | P08582 | 0 | 0 | 0 | 0 | 0 |
| MEMO1 | Q9Y316-2 | 0 | 0 | 44997.5 | 0 | 0 |
| MEOX2 | P50222 | 0 | 0 | 0 | 0 | 0 |
| MEPCE | Q7L2J0 | 0 | 0 | 0 | 0 | 0 |
| MESD | Q14696 | 193376.89 | 628914.7 | 205300.64 | 129877.125 | 0 |
| MEST | Q5EB52-2 | 996441.716 | 298819.01 | 832346.15 | 1787136.15 | 1895619.915 |
| METAP1 | P53582 | 248834.83 | 146537.4 | 102197.59 | 176577.3 | 141809.27 |
| METAP2 | P50579 | 355370.2 | 0 | 345324 | 398865.88 | 223032 |
| METAP2 | P50579-2 | 0 | 0 | 0 | 0 | 0 |
| METTL1 | Q9UBP6 | 0 | 0 | 0 | 0 | 0 |
| METTL1 | Q9UBP6-2 | 0 | 0 | 0 | 0 | 0 |
| METTL14 | Q9HCE5 | 13460.055 | 0 | 0 | 0 | 0 |
| METTL15 | A6NJ78-2 | 0 | 0 | 0 | 0 | 0 |
| METTL16 | Q86W50 | 0 | 0 | 0 | 0 | 0 |
| METTL16 | Q86W50-2 | 0 | 0 | 0 | 0 | 0 |
| METTL26 | Q96S19 | 0 | 0 | 0 | 0 | 0 |
| METTL2B | Q6P1Q9-2 | 0 | 0 | 0 | 0 | 0 |
| METTL3 | Q86U44 | 0 | 0 | 0 | 0 | 0 |
| METTL7A | Q9H8H3 | 0 | 0 | 118652.71 | 0 | 0 |
| MEX3A | A1L020 | 61351.824 | 0 | 0 | 0 | 0 |
| MEX3B | Q6ZN04 | 0 | 0 | 0 | 0 | 0 |
| MEX3D | Q86XN8-2 | 0 | 0 | 0 | 0 | 0 |
| MFAP1 | P55081 | 0 | 0 | 0 | 0 | 0 |
| MFAP2 | P55001-2 | 138632.58 | 116761.47 | 150720.875 | 91685.852 | 67529.737 |
| MFAP4 | P55083-2 | 0 | 62402.89 | 179900.213 | 128468.308 | 128153.283 |
| MFAP5 | Q13361-2 | 0 | 0 | 0 | 0 | 0 |
| MFF | Q9GZY8-2 | 0 | 21989 | 0 | 0 | 0 |
| MFF | Q9GZY8 | 0 | 98025.31 | 0 | 58370.223 | 70853.24 |
| MFGE8 | Q08431-3 | 0 | 0 | 0 | 0 | 0 |

| Gene | ID | s1_16 | s2_21 | s2_22 | s2_23 | s3_31 |
|---|---|---|---|---|---|---|
| MFGE8 | Q08431 | 0 | 69939.336 | 80595.04 | 0 | 0 |
| MFN1 | Q8IWA4 | 0 | 0 | 31945.748 | 31054.146 | 0 |
| MFN2 | O95140-2 | 0 | 0 | 0 | 0 | 0 |
| MFN2 | O95140 | 0 | 34702.152 | 31850.844 | 31262.76 | 29176.041 |
| MFSD10 | Q14728 | 0 | 0 | 36142.887 | 0 | 0 |
| MGA | Q8IWI9-3 | 0 | 0 | 0 | 0 | 0 |
| MGAT1 | P26572 | 0 | 0 | 34289.93 | 33817.734 | 0 |
| MGAT2 | Q10469 | 0 | 0 | 0 | 0 | 0 |
| MGLL | Q99685 | 0 | 0 | 0 | 0 | 0 |
| MGMT | P16455 | 209951.12 | 0 | 183749.11 | 0 | 0 |
| MGP | P08493-2 | 0 | 0 | 0 | 0 | 0 |
| MGST1 | P10620-2 | 0 | 0 | 0 | 0 | 0 |
| MGST2 | Q99735 | 0 | 0 | 0 | 0 | 0 |
| MGST3 | O14880 | 0 | 65646.22 | 63107.14 | 63478.49 | 89541.7 |
| MIA | Q16674 | 0 | 0 | 0 | 0 | 0 |
| MIA2 | Q96PC5-10 | 0 | 0 | 0 | 0 | 0 |
| MIA3 | Q5JRA6-2 | 0 | 26093.793 | 77777.861 | 32672.451 | 26672.277 |
| MIB2 | Q96AX9-11 | 0 | 0 | 0 | 0 | 0 |
| MICAL1 | Q8TDZ2-4 | 0 | 0 | 0 | 0 | 117680.31 |
| MICALL1 | Q8N3F8 | 0 | 0 | 0 | 0 | 0 |
| MICOS10 | Q5TGZ0 | 0 | 0 | 0 | 0 | 0 |
| MICOS13 | Q5XKP0 | 0 | 67502.03 | 0 | 126068.86 | 144742.61 |
| MICU1 | Q9BPX6-2 | 0 | 0 | 0 | 0 | 0 |
| MICU2 | Q8IYU8 | 0 | 0 | 0 | 59970.055 | 169152.474 |
| MID1 | O15344-2 | 0 | 0 | 0 | 0 | 0 |
| MIDEAS | Q6PJG2 | 0 | 0 | 0 | 0 | 42330.836 |
| MIEN1 | Q9BRT3 | 0 | 0 | 0 | 0 | 0 |
| MIER1 | Q8N108-12 | 0 | 0 | 0 | 0 | 0 |
| MIF | P14174 | 980334.43 | 753290.6 | 3001429.5 | 1056644.6 | 0 |
| MIGA1 | Q8NAN2-2 | 0 | 0 | 0 | 0 | 0 |
| MINPP1 | Q9UNW1 | 81943.42 | 73590 | 148955.16 | 141473.02 | 88705.69 |
| MIOS | Q9NXC5-2 | 0 | 0 | 0 | 0 | 0 |
| MKI67 | P46013 | 0 | 0 | 0 | 0 | 0 |
| MLEC | Q14165 | 233011.53 | 88010.836 | 248805.365 | 253855.32 | 276898.93 |
| MLF1 | P58340 | 0 | 0 | 0 | 0 | 0 |
| MLF2 | Q15773 | 0 | 0 | 0 | 0 | 0 |
| MLH1 | P40692 | 0 | 0 | 0 | 0 | 0 |
| MLIP | Q5VWP3-2 | 0 | 0 | 0 | 0 | 0 |
| MLIP | Q5VWP3-3 | 0 | 0 | 0 | 0 | 0 |
| MLIP | Q5VWP3-4 | 0 | 0 | 0 | 0 | 0 |
| MLLT1 | Q03111 | 0 | 0 | 0 | 0 | 0 |
| MLLT11 | Q13015 | 113299.01 | 0 | 0 | 0 | 0 |
| MLYCD | O95822-2 | 0 | 0 | 0 | 0 | 0 |

| Gene | ID | s1_16 | s2_21 | s2_22 | s2_23 | s3_31 |
| --- | --- | --- | --- | --- | --- | --- |
| MMAA | Q8IVH4 | 0 | 0 | 0 | 0 | 0 |
| MMAB | Q96EY8 | 0 | 0 | 0 | 0 | 0 |
| MME | P08473 | 0 | 299180.38 | 192422.39 | 229305.757 | 116181.07 |
| MMP14 | P50281 | 0 | 0 | 0 | 0 | 0 |
| MMP2 | P08253-2 | 0 | 0 | 393506.4 | 349023.78 | 81616.3 |
| MMP8 | P22894 | 0 | 0 | 0 | 0 | 0 |
| MMP9 | P14780 | 0 | 0 | 0 | 0 | 0 |
| MMRN1 | Q13201 | 0 | 0 | 0 | 0 | 0 |
| MMRN2 | Q9H8L6 | 0 | 0 | 0 | 372319.12 | 39423.242 |
| MMS19 | Q96T76-8 | 0 | 18755.71 | 111789.418 | 101120.77 | 0 |
| MMTAG2 | Q9BU76-3 | 0 | 0 | 0 | 0 | 0 |
| MMUT | P22033 | 145414.58 | 0 | 218600.12 | 130428.125 | 0 |
| MNAT1 | P51948 | 0 | 0 | 0 | 0 | 0 |
| MNDA | P41218 | 0 | 0 | 0 | 0 | 0 |
| MOB1B | Q7L9L4-2 | 0 | 0 | 0 | 0 | 0 |
| MOB3A | Q96BX8 | 0 | 0 | 0 | 0 | 0 |
| MOB4 | Q9Y3A3-2 | 0 | 0 | 0 | 0 | 0 |
| MOCS2 | O96007 | 0 | 0 | 85555.484 | 0 | 0 |
| MOCS3 | O95396 | 0 | 0 | 52855.062 | 0 | 0 |
| MOGS | Q13724-2 | 0 | 266604.85 | 323242.323 | 260792.097 | 183675.58 |
| MON2 | Q7Z3U7-2 | 0 | 0 | 0 | 0 | 0 |
| MORC2 | Q9Y6X9-2 | 0 | 0 | 0 | 0 | 0 |
| MORC3 | Q14149 | 0 | 0 | 0 | 0 | 0 |
| MORF4L1 | Q9UBU8-2 | 0 | 0 | 56129.652 | 0 | 0 |
| MOSPD1 | Q9UJG1-2 | 0 | 0 | 0 | 0 | 0 |
| MOSPD2 | Q8NHP6-2 | 0 | 0 | 0 | 0 | 0 |
| MOV10 | Q9HCE1 | 26980.668 | 139850.06 | 115044.57 | 111449.83 | 87968.56 |
| MOXD1 | Q6UVY6-2 | 150421.92 | 0 | 91308.84 | 137417.64 | 0 |
| MPC1 | Q9Y5U8 | 0 | 0 | 0 | 0 | 0 |
| MPC2 | O95563 | 0 | 0 | 0 | 0 | 0 |
| MPDU1 | O75352-2 | 0 | 0 | 0 | 0 | 0 |
| MPDZ | O75970-2 | 0 | 0 | 0 | 0 | 0 |
| MPDZ | O75970-3 | 0 | 0 | 0 | 0 | 0 |
| MPG | P29372-2 | 0 | 0 | 0 | 0 | 0 |
| MPHOSPH10 | O00566 | 0 | 0 | 156288.38 | 0 | 0 |
| MPHOSPH8 | Q99549 | 0 | 0 | 0 | 0 | 0 |
| MPHOSPH8 | Q99549-2 | 0 | 0 | 0 | 0 | 0 |
| MPI | P34949 | 127829.81 | 0 | 112892.94 | 153958.3 | 152066.55 |
| MPI | P34949-2 | 0 | 0 | 0 | 0 | 0 |
| MPO | P05164-2 | 0 | 0 | 62796.336 | 0 | 0 |
| MPP1 | Q00013-2 | 0 | 0 | 151468.16 | 0 | 74789.15 |
| MPP3 | Q13368 | 0 | 0 | 0 | 0 | 0 |
| MPP6 | Q9NZW5 | 0 | 0 | 0 | 0 | 0 |

| Gene | ID | s1_16 | s2_21 | s2_22 | s2_23 | s3_31 |
| --- | --- | --- | --- | --- | --- | --- |
| MPP7 | Q5T2T1 | 0 | 0 | 0 | 0 | 0 |
| MPPED2 | Q15777-2 | 250747.4 | 0 | 105769.25 | 0 | 0 |
| MPRIP | Q6WCQ1-2 | 0 | 0 | 69733.6 | 0 | 0 |
| MPST | P25325-2 | 1071855.4 | 92465.445 | 462654.2 | 650438.3 | 804575.06 |
| MPZ | P25189-2 | 0 | 0 | 0 | 0 | 0 |
| MPZL1 | O95297-2 | 0 | 0 | 0 | 0 | 0 |
| MRC1 | P22897 | 0 | 0 | 0 | 80900.21 | 71467.31 |
| MRC2 | Q9UBG0 | 0 | 315047.131 | 500271.09 | 595347.94 | 479923.16 |
| MRE11 | P49959-2 | 138584.852 | 67941.875 | 111868.81 | 113572.445 | 120003.914 |
| MRFAP1 | Q9Y605 | 0 | 0 | 0 | 0 | 0 |
| MRGBP | Q9NV56 | 0 | 0 | 0 | 0 | 0 |
| MRI1 | Q9BV20 | 0 | 0 | 0 | 0 | 0 |
| MRPL1 | Q9BYD6 | 0 | 0 | 128671.42 | 0 | 0 |
| MRPL10 | Q7Z7H8-2 | 0 | 0 | 0 | 0 | 0 |
| MRPL11 | Q9Y3B7-2 | 0 | 0 | 0 | 0 | 0 |
| MRPL12 | P52815 | 338833.9 | 0 | 158642.84 | 261248.17 | 244461.583 |
| MRPL13 | Q9BYD1 | 0 | 0 | 0 | 0 | 0 |
| MRPL14 | Q6P1L8 | 0 | 0 | 0 | 0 | 0 |
| MRPL15 | Q9P015 | 38452.832 | 0 | 0 | 62025.7 | 0 |
| MRPL16 | Q9NX20 | 0 | 0 | 0 | 0 | 0 |
| MRPL17 | Q9NRX2 | 0 | 0 | 0 | 0 | 0 |
| MRPL19 | P49406 | 0 | 0 | 0 | 0 | 0 |
| MRPL2 | Q5T653 | 0 | 0 | 0 | 0 | 54888.117 |
| MRPL21 | Q7Z2W9 | 0 | 0 | 0 | 56684.34 | 61069.83 |
| MRPL22 | Q9NWU5-2 | 0 | 0 | 0 | 0 | 0 |
| MRPL23 | Q16540 | 0 | 0 | 0 | 0 | 0 |
| MRPL24 | Q96A35 | 0 | 0 | 0 | 0 | 0 |
| MRPL3 | P09001 | 0 | 0 | 0 | 0 | 0 |
| MRPL37 | Q9BZE1 | 0 | 0 | 0 | 0 | 0 |
| MRPL38 | Q96DV4-2 | 0 | 0 | 0 | 0 | 0 |
| MRPL39 | Q9NYK5-2 | 0 | 0 | 0 | 0 | 0 |
| MRPL4 | Q9BYD3 | 0 | 0 | 0 | 0 | 0 |
| MRPL40 | Q9NQ50 | 187064.4 | 0 | 64036.35 | 0 | 0 |
| MRPL41 | Q8IXM3 | 0 | 0 | 0 | 0 | 0 |
| MRPL44 | Q9H9J2 | 0 | 65708.27 | 38475.305 | 65079.13 | 63215.156 |
| MRPL45 | Q9BRJ2 | 0 | 0 | 0 | 0 | 0 |
| MRPL46 | Q9H2W6 | 0 | 0 | 0 | 0 | 0 |
| MRPL47 | Q9HD33-2 | 0 | 0 | 0 | 0 | 0 |
| MRPL48 | Q96GC5-3 | 0 | 0 | 0 | 0 | 0 |
| MRPL49 | Q13405 | 0 | 0 | 0 | 0 | 0 |
| MRPL50 | Q8N5N7 | 0 | 0 | 0 | 108753.07 | 0 |
| MRPL51 | Q4U2R6 | 0 | 0 | 0 | 0 | 49946.414 |
| MRPL53 | Q96EL3 | 0 | 0 | 0 | 0 | 0 |

| Gene | ID | s1_16 | s2_21 | s2_22 | s2_23 | s3_31 |
|---|---|---|---|---|---|---|
| MRPL57 | Q9BQC6 | 0 | 0 | 0 | 0 | 0 |
| MRPL9 | Q9BYD2 | 0 | 0 | 0 | 0 | 0 |
| MRPS10 | P82664 | 0 | 0 | 0 | 0 | 0 |
| MRPS11 | P82912-2 | 0 | 0 | 0 | 0 | 0 |
| MRPS17 | Q9Y2R5 | 0 | 0 | 0 | 0 | 0 |
| MRPS18A | Q9NVS2-2 | 0 | 0 | 0 | 0 | 0 |
| MRPS18B | Q9Y676 | 0 | 0 | 0 | 0 | 0 |
| MRPS21 | P82921 | 0 | 0 | 0 | 0 | 0 |
| MRPS22 | P82650 | 0 | 0 | 54961.133 | 0 | 0 |
| MRPS23 | Q9Y3D9 | 0 | 0 | 0 | 0 | 0 |
| MRPS25 | P82663-2 | 0 | 0 | 0 | 0 | 0 |
| MRPS25 | P82663 | 0 | 0 | 0 | 0 | 0 |
| MRPS26 | Q9BYN8 | 0 | 0 | 40969.727 | 0 | 61022.89 |
| MRPS27 | Q92552-2 | 0 | 0 | 145841.31 | 151699.34 | 0 |
| MRPS28 | Q9Y2Q9 | 99864.35 | 0 | 0 | 104898.84 | 0 |
| MRPS31 | Q92665 | 0 | 0 | 0 | 0 | 0 |
| MRPS34 | P82930 | 0 | 0 | 0 | 0 | 0 |
| MRPS35 | P82673 | 0 | 0 | 0 | 0 | 0 |
| MRPS36 | P82909 | 0 | 0 | 0 | 0 | 0 |
| MRPS9 | P82933 | 0 | 0 | 0 | 0 | 0 |
| MRRF | Q96E11-3 | 0 | 0 | 841176.7 | 0 | 0 |
| MRTO4 | Q9UKD2 | 3315324.8 | 0 | 0 | 0 | 86187.83 |
| MSANTD2 | Q6P1R3-3 | 0 | 0 | 0 | 0 | 0 |
| MSH2 | P43246 | 501148.019 | 115521.86 | 320978.6 | 264432.6 | 175790.55 |
| MSH3 | P20585 | 0 | 0 | 0 | 0 | 0 |
| MSH6 | P52701 | 193579.304 | 99524.93 | 146178.98 | 114554.99 | 0 |
| MSH6 | P52701-3 | 0 | 0 | 0 | 0 | 0 |
| MSI1 | O43347 | 365167.99 | 0 | 0 | 45434.1 | 0 |
| MSI2 | Q96DH6-2 | 392339.77 | 150515.905 | 171821.92 | 159736.16 | 0 |
| MSL1 | Q68DK7 | 0 | 0 | 0 | 0 | 0 |
| MSLN | Q13421-4 | 0 | 0 | 0 | 0 | 0 |
| MSMO1 | Q15800-2 | 0 | 0 | 0 | 0 | 0 |
| MSN | P26038 | 1054448.19 | 336889.4 | 818031.25 | 1228114.69 | 903613.2 |
| MSRA | Q9UJ68-2 | 0 | 0 | 0 | 0 | 0 |
| MSRB3 | Q8IXL7-2 | 0 | 0 | 0 | 0 | 0 |
| MTA1 | Q13330 | 143548.72 | 0 | 180235.66 | 0 | 0 |
| MTA1 | Q13330-3 | 52796.727 | 0 | 0 | 0 | 0 |
| MTA2 | O94776 | 138082.73 | 299328.16 | 174057.56 | 0 | 0 |
| MTA3 | Q9BTC8-2 | 112899.89 | 0 | 190298.05 | 75440.28 | 0 |
| MTAP | Q13126 | 855142.4 | 212114 | 426148.72 | 366302.66 | 339567.9 |
| MTAP | Q13126-2 | 77246.164 | 0 | 0 | 0 | 0 |
| MTARC2 | Q969Z3 | 0 | 0 | 0 | 0 | 0 |
| MT-ATP6 | P00846 | 0 | 0 | 0 | 0 | 0 |

| Gene | ID | s1_16 | s2_21 | s2_22 | s2_23 | s3_31 |
|---|---|---|---|---|---|---|
| MT-ATP8 | P03928 | 0 | 0 | 0 | 0 | 0 |
| MTCH1 | Q9NZJ7-2 | 0 | 0 | 50252.633 | 0 | 0 |
| MTCH2 | Q9Y6C9 | 0 | 63942.816 | 82681.75 | 61916.055 | 61662.883 |
| MT-CO1 | P00395 | 0 | 84272.57 | 152715.72 | 115683.586 | 138870.6 |
| MT-CO2 | P00403 | 265208.9 | 364625.47 | 597543.57 | 205979.1 | 278875.62 |
| MT-CO3 | P00414 | 0 | 0 | 0 | 0 | 0 |
| MT-CYB | P00156 | 0 | 0 | 0 | 0 | 0 |
| MTDH | Q86UE4 | 245173.86 | 100602.306 | 209667.45 | 36010.914 | 0 |
| MTFR1L | Q9H019-3 | 33076.777 | 0 | 0 | 38702.477 | 48201.605 |
| MTG2 | Q9H4K7 | 0 | 0 | 0 | 0 | 0 |
| MTHFD1 | P11586 | 575459.223 | 281123.253 | 543179.94 | 583614.3 | 529212.18 |
| MTHFD1L | Q6UB35 | 0 | 0 | 0 | 0 | 0 |
| MTHFR | P42898-2 | 0 | 0 | 0 | 0 | 0 |
| MTHFS | P49914-2 | 0 | 0 | 0 | 0 | 0 |
| MTHFSD | Q2M296-2 | 0 | 0 | 0 | 0 | 0 |
| MTM1 | Q13496 | 0 | 0 | 0 | 0 | 0 |
| MTMR1 | Q13613-2 | 0 | 0 | 0 | 0 | 0 |
| MTMR12 | Q9C0I1-2 | 0 | 0 | 0 | 0 | 0 |
| MTMR2 | Q13614 | 0 | 0 | 0 | 0 | 0 |
| MTMR6 | Q9Y217-2 | 0 | 0 | 0 | 0 | 0 |
| MT-ND1 | P03886 | 0 | 66035.29 | 42372.05 | 63088 | 0 |
| MT-ND2 | P03891 | 0 | 0 | 0 | 0 | 0 |
| MT-ND3 | P03897 | 0 | 0 | 0 | 0 | 0 |
| MT-ND4 | P03905 | 0 | 0 | 28579.766 | 27946.008 | 24156.6 |
| MT-ND5 | P03915 | 0 | 43020.504 | 36338.992 | 0 | 0 |
| MT-ND6 | P03923 | 0 | 0 | 0 | 0 | 0 |
| MTOR | P42345 | 0 | 31002.621 | 33069.277 | 26643.033 | 119379.58 |
| MTPN | P58546 | 176560.53 | 754759.4 | 556159.1 | 0 | 0 |
| MTR | Q99707-2 | 93174.44 | 0 | 103493.56 | 142296.56 | 104286.91 |
| MTRES1 | Q9P0P8 | 0 | 0 | 0 | 0 | 0 |
| MTREX | P42285 | 0 | 0 | 143369.89 | 0 | 162153.4 |
| MTSS2 | Q765P7 | 0 | 0 | 0 | 0 | 0 |
| MTURN | Q8N3F0 | 0 | 0 | 0 | 0 | 0 |
| MTX1 | Q13505-3 | 0 | 0 | 0 | 0 | 0 |
| MTX1 | Q13505 | 0 | 0 | 0 | 0 | 34652.26 |
| MTX2 | O75431 | 0 | 46635.117 | 52471.14 | 82095.63 | 106690.04 |
| MTX3 | Q5HYI7 | 0 | 0 | 0 | 0 | 0 |
| MUC5B | Q9HC84 | 0 | 0 | 0 | 0 | 0 |
| MUSTN1 | Q8IVN3 | 0 | 0 | 0 | 0 | 0 |
| MVB12A | Q96EY5-2 | 0 | 0 | 96484.28 | 54143.88 | 52464.53 |
| MVB12B | Q9H7P6-2 | 0 | 0 | 0 | 0 | 0 |
| MVD | P53602 | 0 | 0 | 57219.89 | 145919.83 | 114167.52 |
| MVK | Q03426 | 0 | 0 | 0 | 0 | 0 |

| Gene | ID | s1_16 | s2_21 | s2_22 | s2_23 | s3_31 |
|---|---|---|---|---|---|---|
| MVP | Q14764 | 0 | 0 | 0 | 0 | 0 |
| MXRA5 | Q9NR99 | 44610.973 | 273994.292 | 161140.766 | 241963.4 | 183581.37 |
| MXRA7 | P84157-2 | 0 | 0 | 0 | 0 | 0 |
| MXRA7 | P84157-3 | 0 | 0 | 0 | 0 | 0 |
| MXRA8 | Q9BRK3-2 | 0 | 0 | 0 | 0 | 0 |
| MYADM | Q96S97 | 0 | 382040.335 | 782044.51 | 319759.73 | 41748.582 |
| MYBBP1A | Q9BQG0-2 | 0 | 0 | 132075.6 | 126930.734 | 110779.94 |
| MYBPC1 | Q00872-4 | 0 | 2036982.58 | 2463225.3 | 3643820.947 | 3235457.57 |
| MYBPC1 | Q00872-6 | 0 | 2036751.65 | 2375577.12 | 3560158.52 | 3191647.08 |
| MYBPC1 | Q00872-7 | 0 | 2036982.58 | 2376016.6 | 3661087.22 | 3271205.044 |
| MYBPC2 | Q14324 | 0 | 0 | 0 | 501989.53 | 212581.06 |
| MYBPH | Q13203 | 0 | 770769.56 | 1010703.648 | 986814.31 | 317032.21 |
| MYCBP | Q99417 | 0 | 0 | 0 | 0 | 0 |
| MYCBP2 | O75592-2 | 0 | 23055.445 | 28809.348 | 21714.688 | 20684.332 |
| MYDGF | Q969H8 | 0 | 359439.28 | 348511.84 | 127215.85 | 0 |
| MYEF2 | Q9P2K5-2 | 0 | 0 | 0 | 0 | 0 |
| MYEF2 | Q9P2K5 | 0 | 0 | 0 | 0 | 0 |
| MYG1 | Q9HB07 | 616077.06 | 0 | 306406.84 | 411687.97 | 269454.44 |
| MYH1 | P12882 | 1737867.89 | 12350159.6 | 10862301.92 | 10259766.77 | 5343994.19 |
| MYH10 | P35580-2 | 3035124.264 | 1029190.888 | 2523356.53 | 1847271.555 | 2099690.276 |
| MYH11 | P35749-2 | 2353356.97 | 787521.86 | 1954259.483 | 1126369.232 | 1694936.24 |
| MYH11 | P35749-3 | 146662.69 | 140074.4 | 151893.47 | 153129.4 | 112521.18 |
| MYH13 | Q9UKX3 | 2146326.56 | 22104838.13 | 15484220.06 | 14771561.4 | 9651202.1 |
| MYH14 | Q7Z406-2 | 1186935.605 | 2047964.42 | 1612041.075 | 825139.45 | 764449.09 |
| MYH15 | Q9Y2K3 | 0 | 0 | 0 | 0 | 0 |
| MYH2 | Q9UKX2 | 1707321.92 | 13826191.64 | 11995644.43 | 10584696.13 | 5596716.88 |
| MYH3 | P11055 | 2115514.18 | 35680652.44 | 31589312.18 | 24973573.4 | 15230833.65 |
| MYH4 | Q9Y623 | 2124789.16 | 16428566.44 | 13876243.3 | 14294703.9 | 8345767.6 |
| MYH6 | P13533 | 1523442.13 | 10055924.74 | 8498373.45 | 8329976.74 | 4458209.95 |
| MYH7 | P12883 | 1320337.11 | 6628220.01 | 6752544.36 | 7061259.84 | 5406634.61 |
| MYH7B | A7E2Y1 | 863420.8 | 35530107.9 | 43422120.12 | 14204563.98 | 1797896.43 |
| MYH7B | A7E2Y1-3 | 0 | 0 | 0 | 0 | 0 |
| MYH8 | P13535 | 1913415.8 | 12204671.18 | 12269076.66 | 11119969.96 | 7738332.58 |
| MYH9 | P35579 | 2283062.68 | 1051267.125 | 2824285.282 | 3140671.53 | 2869609.433 |
| MYL1 | P05976 | 1039451.24 | 10133935.1 | 11737872.72 | 6836037.6 | 4110823.8 |
| MYL1 | P05976-2 | 983061.32 | 9797318.44 | 10991780.34 | 6369112.25 | 3290701.53 |
| MYL10 | Q9BUA6 | 0 | 0 | 0 | 0 | 0 |
| MYL12B | O14950 | 1914405.63 | 625980.67 | 1967883.08 | 1537991.54 | 1158854.786 |
| MYL2 | P10916 | 0 | 0 | 529116.7 | 791443.1 | 1277771.1 |
| MYL3 | P08590 | 446814 | 9643128.902 | 1934667.65 | 1638990.42 | 615317.52 |
| MYL4 | P12829 | 0 | 3626638.5 | 1571710.8 | 1675500.164 | 2006186.39 |
| MYL5 | Q02045 | 0 | 0 | 1948361.5 | 2935608.8 | 1765429.2 |
| MYL6 | P60660 | 8805824.52 | 2830819.84 | 5375333.69 | 1783424.6 | 974546.23 |

| Gene | ID | s1_16 | s2_21 | s2_22 | s2_23 | s3_31 |
| --- | --- | --- | --- | --- | --- | --- |
| MYL6 | P60660-2 | 8943379.515 | 2829634.15 | 5379748.92 | 1799266.94 | 972163.95 |
| MYL6B | P14649 | 1097178.42 | 643372.22 | 1587642.384 | 2019288.62 | 2252657.74 |
| MYL9 | P24844 | 1509014.122 | 511577.88 | 1226076.96 | 1024409.25 | 758050.19 |
| MYLK | Q15746-11 | 0 | 0 | 0 | 79755.516 | 0 |
| MYLK2 | Q9H1R3 | 0 | 0 | 0 | 0 | 0 |
| MYLPF | Q96A32 | 456381.01 | 8248222.12 | 14481798.48 | 12971359.88 | 7426701.75 |
| MYO18A | Q92614-2 | 17526.092 | 200427.22 | 166390.294 | 240578.417 | 235724.021 |
| MYO18B | Q8IUG5 | 0 | 0 | 0 | 44776.26 | 60774.12 |
| MYO18B | Q8IUG5-2 | 0 | 0 | 0 | 0 | 0 |
| MYO1B | O43795-2 | 0 | 61851.844 | 234932.36 | 292607.625 | 256266.575 |
| MYO1C | O00159 | 0 | 470953.53 | 245317.28 | 321559.795 | 242762.44 |
| MYO1C | O00159-2 | 0 | 0 | 0 | 0 | 0 |
| MYO1D | O94832 | 0 | 0 | 0 | 0 | 0 |
| MYO1E | Q12965 | 0 | 0 | 37741.27 | 0 | 0 |
| MYO1G | B0I1T2-3 | 0 | 0 | 0 | 0 | 0 |
| MYO5C | Q9NQX4 | 0 | 0 | 0 | 0 | 0 |
| MYO6 | Q9UM54-1 | 0 | 0 | 71592.52 | 0 | 43433.656 |
| MYO9B | Q13459-2 | 0 | 0 | 48917.793 | 0 | 0 |
| MYOC | Q99972 | 0 | 0 | 0 | 0 | 0 |
| MYOF | Q9NZM1-3 | 0 | 0 | 213756.05 | 220974.4 | 249396.88 |
| MYOF | Q9NZM1-2 | 0 | 0 | 0 | 0 | 0 |
| MYOF | Q9NZM1-6 | 0 | 37352.15 | 44259.277 | 53612.164 | 51794.88 |
| MYOM1 | P52179-2 | 175906.56 | 289761.1 | 564564.78 | 683544.117 | 719525.155 |
| MYOM1 | P52179 | 172435.53 | 284662.22 | 320716.94 | 357126.53 | 405122.22 |
| MYOM2 | P54296 | 286524.94 | 529101.395 | 597434.255 | 711121.02 | 714311.075 |
| MYOM3 | Q5VTT5 | 0 | 135305.22 | 257950.64 | 417727.35 | 470808.643 |
| MYOT | Q9UBF9 | 65602.44 | 234872.12 | 561118.46 | 423069.716 | 300759.12 |
| MYOZ1 | Q9NP98 | 296144.87 | 162165.27 | 448480.61 | 246973.89 | 538786.97 |
| MYOZ2 | Q9NPC6 | 0 | 83111.56 | 99658.03 | 273007 | 307331.966 |
| MYOZ3 | Q8TDC0-2 | 0 | 0 | 0 | 0 | 0 |
| MYOZ3 | Q8TDC0 | 0 | 0 | 0 | 0 | 0 |
| MYPN | Q86TC9 | 0 | 0 | 0 | 55070.785 | 64739.848 |
| MZT1 | Q08AG7 | 0 | 0 | 0 | 0 | 52503.63 |
| N4BP1 | O75113 | 0 | 0 | 0 | 0 | 0 |
| N4BP2 | Q86UW6-2 | 0 | 0 | 0 | 0 | 0 |
| NAA10 | P41227 | 0 | 0 | 0 | 0 | 0 |
| NAA10 | P41227-2 | 0 | 0 | 0 | 0 | 0 |
| NAA15 | Q9BXJ9 | 95645.6 | 0 | 339604.38 | 101879.14 | 95262.54 |
| NAA25 | Q14CX7 | 0 | 0 | 0 | 0 | 0 |
| NAA50 | Q9GZZ1 | 0 | 0 | 216005.48 | 0 | 0 |
| NAB2 | Q15742 | 0 | 0 | 0 | 0 | 0 |
| NABP2 | Q9BQ15 | 0 | 0 | 0 | 0 | 0 |
| NACA | E9PAV3 | 1183358.15 | 1346653.788 | 751075.545 | 568818.035 | 300543.71 |

| Gene | ID | s1_16 | s2_21 | s2_22 | s2_23 | s3_31 |
| --- | --- | --- | --- | --- | --- | --- |
| NACA2 | Q9H009 | 0 | 0 | 0 | 0 | 0 |
| NACC1 | Q96RE7 | 0 | 0 | 0 | 0 | 38465.625 |
| NADK2 | Q4G0N4 | 239654.27 | 0 | 246027.56 | 0 | 0 |
| NADK2 | Q4G0N4-2 | 0 | 0 | 0 | 0 | 0 |
| NAE1 | Q13564-2 | 247778.03 | 246717.56 | 205479.48 | 252717.97 | 202170.19 |
| NAF1 | Q96HR8-2 | 0 | 0 | 0 | 0 | 0 |
| NAGA | P17050 | 97888.65 | 147391.28 | 128296.87 | 139544.6 | 0 |
| NAGK | Q9UJ70 | 203852.02 | 609542.2 | 354853.28 | 357166.56 | 125012.914 |
| NAGK | Q9UJ70-2 | 0 | 0 | 0 | 0 | 0 |
| NAGLU | P54802 | 0 | 0 | 0 | 0 | 0 |
| NAMPT | P43490 | 244760.34 | 0 | 100445.62 | 121479.64 | 104385.89 |
| NANP | Q8TBE9 | 0 | 0 | 0 | 0 | 0 |
| NANS | Q9NR45 | 450049.88 | 458223.62 | 278829.8 | 264135.28 | 202083.38 |
| NAP1L1 | P55209-2 | 3586386.744 | 1166528.9 | 1549714.2 | 1216310.9 | 753208.9 |
| NAP1L4 | Q99733-2 | 822418.154 | 358528.88 | 392652.47 | 433945.12 | 442148.4 |
| NAPA | P54920 | 251023.1 | 818798.25 | 260829.31 | 214503.03 | 165873.55 |
| NAPG | Q99747-2 | 0 | 0 | 0 | 0 | 0 |
| NAPRT | Q6XQN6-2 | 133705.64 | 0 | 0 | 131351.05 | 99518.97 |
| NARS1 | O43776 | 291992.66 | 579216.94 | 349540.12 | 486231.3 | 275053.53 |
| NASP | P49321 | 3334338.925 | 1004098.6 | 1000884.3 | 873913.536 | 486629.4 |
| NASP | P49321-4 | 2818743.8 | 1298451.1 | 1060271 | 784245.56 | 420691 |
| NAT10 | Q9H0A0 | 0 | 0 | 73797.72 | 95114.164 | 0 |
| NAT10 | Q9H0A0-2 | 0 | 0 | 0 | 0 | 0 |
| NAXD | Q8IW45 | 72565.45 | 0 | 126606.87 | 0 | 0 |
| NAXD | Q8IW45-2 | 0 | 0 | 0 | 0 | 0 |
| NAXE | Q8NCW5-2 | 373480.72 | 174239.05 | 385854.3 | 0 | 0 |
| NBAS | A2RRP1-2 | 0 | 0 | 0 | 0 | 0 |
| NBAS | A2RRP1 | 0 | 32930.484 | 34918.37 | 31094.82 | 31257.16 |
| NBN | O60934 | 0 | 0 | 0 | 0 | 0 |
| NBPF19 | A0A087WUL8 | 0 | 0 | 0 | 0 | 0 |
| NBPF9 | P0DPF3 | 0 | 0 | 0 | 0 | 0 |
| NCALD | P61601 | 0 | 223470.98 | 261647.48 | 278328.3 | 147716.2 |
| NCAM1 | P13591-1 | 342246.12 | 376520.53 | 497963.384 | 607526.568 | 530642.758 |
| NCAM2 | O15394 | 0 | 0 | 0 | 0 | 0 |
| NCAPD2 | Q15021 | 0 | 0 | 106139.09 | 0 | 0 |
| NCAPG | Q9BPX3 | 197052.33 | 27229.777 | 280286.322 | 119641.32 | 0 |
| NCAPH | Q15003 | 0 | 0 | 61165.805 | 108480.81 | 0 |
| NCBP1 | Q09161 | 134192.45 | 0 | 146346.177 | 113164.91 | 127251.805 |
| NCBP2 | P52298 | 0 | 0 | 0 | 0 | 0 |
| NCBP3 | Q53F19 | 0 | 0 | 0 | 0 | 0 |
| NCBP3 | Q53F19-2 | 0 | 0 | 0 | 0 | 0 |
| NCCRP1 | Q6ZVX7 | 0 | 0 | 0 | 0 | 0 |
| NCDN | Q9UBB6-2 | 0 | 0 | 0 | 0 | 0 |

| Gene | ID | s1_16 | s2_21 | s2_22 | s2_23 | s3_31 |
|---|---|---|---|---|---|---|
| NCEH1 | Q6PIU2-2 | 0 | 0 | 0 | 0 | 0 |
| NCF1B | A6NI72 | 0 | 0 | 0 | 0 | 0 |
| NCK1 | P16333 | 0 | 0 | 0 | 0 | 0 |
| NCK2 | O43639 | 0 | 0 | 0 | 0 | 0 |
| NCKAP1 | Q9Y2A7-2 | 0 | 34434.85 | 155927.383 | 158997.09 | 0 |
| NCL | P19338 | 3893519.58 | 920936.327 | 1915339.2 | 2357452.52 | 1588840.46 |
| NCLN | Q969V3-2 | 0 | 15156.346 | 27292.78 | 21469.703 | 27236.773 |
| NCOA5 | Q9HCD5 | 89541.138 | 76507.53 | 197787.106 | 126448.545 | 0 |
| NCOR1 | O75376-2 | 0 | 0 | 0 | 0 | 0 |
| NCOR2 | Q9Y618-4 | 20989.293 | 0 | 0 | 40182.254 | 43250.312 |
| NCS1 | P62166 | 0 | 0 | 70920.83 | 98374.58 | 80344.47 |
| NCSTN | Q92542-2 | 0 | 31020.592 | 138679.82 | 157287.367 | 29616.88 |
| NDC1 | Q9BTX1-2 | 0 | 37637.63 | 39690.52 | 40341.38 | 0 |
| NDE1 | Q9NXR1-1 | 0 | 0 | 0 | 0 | 0 |
| NDEL1 | Q9GZM8-2 | 0 | 0 | 0 | 0 | 0 |
| NDFIP1 | Q9BT67-2 | 0 | 0 | 0 | 0 | 0 |
| NDRG1 | Q92597 | 0 | 0 | 0 | 0 | 0 |
| NDRG2 | Q9UN36 | 519302.78 | 791879.7 | 364795.25 | 479724.75 | 366840.72 |
| NDRG2 | Q9UN36-3 | 0 | 0 | 0 | 0 | 0 |
| NDRG3 | Q9UGV2 | 0 | 0 | 66905.41 | 0 | 0 |
| NDUFA1 | O15239 | 0 | 0 | 0 | 0 | 0 |
| NDUFA10 | O95299 | 301564.66 | 66063.664 | 400173.44 | 457785.765 | 353711.327 |
| NDUFA10 | O95299-2 | 0 | 0 | 0 | 0 | 0 |
| NDUFA11 | Q86Y39-2 | 0 | 0 | 0 | 0 | 0 |
| NDUFA11 | Q86Y39 | 0 | 190930.47 | 166722.83 | 96206.57 | 91704.89 |
| NDUFA12 | Q9UI09 | 63713.77 | 0 | 0 | 0 | 0 |
| NDUFA13 | Q9P0J0-2 | 0 | 0 | 0 | 0 | 0 |
| NDUFA13 | Q9P0J0 | 131836.86 | 263932.03 | 240471.39 | 105932.38 | 84076.41 |
| NDUFA2 | O43678 | 42723.086 | 62561.105 | 70528.87 | 65040.117 | 48808.684 |
| NDUFA3 | O95167 | 0 | 0 | 0 | 0 | 67624.85 |
| NDUFA4 | O00483 | 0 | 0 | 0 | 0 | 0 |
| NDUFA5 | Q16718 | 64402.19 | 0 | 86435.86 | 0 | 0 |
| NDUFA5 | Q16718-2 | 0 | 0 | 0 | 0 | 0 |
| NDUFA6 | P56556 | 94866.41 | 0 | 117281.24 | 0 | 68658.54 |
| NDUFA7 | O95182 | 52815.684 | 0 | 0 | 0 | 0 |
| NDUFA8 | P51970 | 182400.64 | 159221.33 | 0 | 194757.9 | 233620.94 |
| NDUFA9 | Q16795 | 0 | 104869.954 | 205755.573 | 202398.1 | 154818.993 |
| NDUFAB1 | O14561 | 308776.16 | 0 | 285155.4 | 150043.05 | 0 |
| NDUFAF1 | Q9Y375 | 0 | 0 | 0 | 0 | 0 |
| NDUFAF3 | Q9BU61 | 0 | 0 | 0 | 0 | 51210.414 |
| NDUFAF4 | Q9P032 | 0 | 0 | 0 | 38316.777 | 55157.098 |
| NDUFAF5 | Q5TEU4 | 0 | 0 | 0 | 0 | 0 |
| NDUFAF6 | Q330K2-2 | 0 | 0 | 0 | 0 | 0 |

| Gene | ID | s1_16 | s2_21 | s2_22 | s2_23 | s3_31 |
|---|---|---|---|---|---|---|
| NDUFB1 | O75438 | 0 | 0 | 0 | 0 | 0 |
| NDUFB10 | O96000 | 86796.15 | 114783.16 | 102795.64 | 70261.83 | 67827.99 |
| NDUFB11 | Q9NX14-2 | 0 | 0 | 0 | 0 | 0 |
| NDUFB2 | O95178 | 0 | 0 | 0 | 0 | 0 |
| NDUFB3 | O43676 | 72925.28 | 0 | 0 | 0 | 0 |
| NDUFB4 | O95168-2 | 0 | 0 | 0 | 0 | 0 |
| NDUFB5 | O43674 | 0 | 0 | 0 | 0 | 41764.54 |
| NDUFB5 | O43674-2 | 0 | 0 | 19336.457 | 0 | 23776.535 |
| NDUFB6 | O95139 | 0 | 0 | 0 | 79595.65 | 71007.8 |
| NDUFB7 | P17568 | 32514.133 | 43807.484 | 0 | 54158.16 | 42826.37 |
| NDUFB8 | O95169 | 0 | 0 | 0 | 0 | 0 |
| NDUFB8 | O95169-3 | 0 | 0 | 24813.213 | 0 | 0 |
| NDUFB9 | Q9Y6M9 | 164243.25 | 126901.09 | 113405.24 | 0 | 0 |
| NDUFC2 | O95298 | 0 | 0 | 0 | 0 | 0 |
| NDUFS1 | P28331-2 | 559948.1 | 481851.294 | 633730.704 | 562178.834 | 413539.96 |
| NDUFS2 | O75306 | 0 | 118878.88 | 308525.777 | 328498.72 | 266999.39 |
| NDUFS3 | O75489 | 334006.757 | 111550.63 | 301549.56 | 320969.45 | 278531.34 |
| NDUFS4 | O43181 | 0 | 0 | 0 | 83626.75 | 0 |
| NDUFS5 | O43920 | 26373.537 | 0 | 0 | 0 | 0 |
| NDUFS6 | O75380 | 47007.3 | 0 | 89930.77 | 0 | 148985.706 |
| NDUFS7 | O75251 | 66394.19 | 0 | 0 | 0 | 0 |
| NDUFS7 | O75251-2 | 0 | 0 | 0 | 0 | 0 |
| NDUFS8 | O00217 | 34557.14 | 76346.07 | 100437.14 | 77059.805 | 67388.4 |
| NDUFV1 | P49821-2 | 275773.165 | 229260.75 | 217864.16 | 359258.93 | 275887.09 |
| NDUFV2 | P19404 | 35746.113 | 131290.11 | 265561.06 | 152687.03 | 56454.883 |
| NDUFV3 | P56181-2 | 0 | 0 | 88037.36 | 0 | 0 |
| NDUFV3 | P56181 | 0 | 0 | 0 | 0 | 0 |
| NEB | P20929-2 | 444362.07 | 980019.8 | 1282038.19 | 1173913.84 | 1320389.6 |
| NEB | P20929-3 | 444362.07 | 980019.8 | 1180594.36 | 1173913.84 | 1215362.73 |
| NEBL | O76041 | 0 | 0 | 0 | 0 | 0 |
| NEBL | O76041-2 | 0 | 0 | 0 | 0 | 0 |
| NECAP1 | Q8NC96 | 0 | 0 | 82968.414 | 146660.55 | 79011.9 |
| NECAP1 | Q8NC96-2 | 0 | 0 | 0 | 38328.043 | 44763.234 |
| NECAP2 | Q9NVZ3-2 | 162767.39 | 0 | 127557.375 | 134038.1 | 94381.05 |
| NECTIN1 | Q15223 | 0 | 0 | 0 | 0 | 0 |
| NECTIN2 | Q92692-2 | 0 | 0 | 59928.047 | 82371.9 | 0 |
| NECTIN3 | Q9NQS3-2 | 0 | 0 | 0 | 0 | 0 |
| NEDD1 | Q8NHV4-2 | 22936.664 | 0 | 44217.336 | 0 | 39317.27 |
| NEDD4 | P46934-4 | 0 | 0 | 0 | 52541.324 | 58867.715 |
| NEDD4L | Q96PU5-2 | 0 | 0 | 41656.516 | 0 | 0 |
| NEDD8 | Q15843 | 92345.734 | 240930.44 | 223135.78 | 153781.61 | 0 |
| NEFH | P12036-2 | 6532384.5 | 395050.13 | 211176.76 | 297256.35 | 273796.39 |
| NEFL | P07196 | 1223055 | 1773968.3 | 654857.03 | 999688.81 | 745925.58 |

| Gene | ID | s1_16 | s2_21 | s2_22 | s2_23 | s3_31 |
|---|---|---|---|---|---|---|
| NEFM | P07197 | 669374.9 | 1067103.245 | 899304.61 | 812389.52 | 695498.32 |
| NEGR1 | Q7Z3B1 | 0 | 0 | 83796.25 | 0 | 0 |
| NEK6 | Q9HC98 | 0 | 0 | 0 | 0 | 0 |
| NEK7 | Q8TDX7 | 0 | 0 | 86332.05 | 0 | 0 |
| NEK9 | Q8TD19 | 0 | 81868.945 | 117102.53 | 0 | 0 |
| NELFA | Q9H3P2 | 0 | 0 | 0 | 0 | 0 |
| NELFB | Q8WX92-2 | 0 | 0 | 134288.66 | 0 | 0 |
| NELFCD | Q8IXH7-4 | 0 | 0 | 55340.094 | 0 | 0 |
| NELFE | P18615-3 | 219105.526 | 0 | 141121.95 | 156413.81 | 86181.21 |
| NEMF | O60524-3 | 0 | 0 | 0 | 0 | 0 |
| NENF | Q9UMX5 | 0 | 0 | 0 | 0 | 0 |
| NEO1 | Q92859-2 | 0 | 0 | 0 | 26283.545 | 0 |
| NES | P48681 | 685656.43 | 2059107.96 | 1987290.827 | 2274395.15 | 1761682.67 |
| NEXN | Q0ZGT2 | 0 | 462995.88 | 390222.3 | 389283.8 | 356986.38 |
| NEXN | Q0ZGT2-2 | 0 | 463139.25 | 389344.7 | 429450.48 | 356985.53 |
| NF1 | P21359-2 | 0 | 0 | 0 | 0 | 0 |
| NFATC1 | O95644-4 | 0 | 0 | 0 | 0 | 0 |
| NFATC4 | Q14934-2 | 0 | 0 | 0 | 0 | 0 |
| NFIA | Q12857-3 | 0 | 0 | 83449.71 | 203307.795 | 57385.773 |
| NFIB | O00712-4 | 0 | 103405.77 | 85747.984 | 189756.56 | 0 |
| NFIB | O00712 | 0 | 81396.5 | 0 | 77491.08 | 68999.555 |
| NFIC | P08651-2 | 0 | 0 | 92216.84 | 198093.76 | 176013.38 |
| NFIX | Q14938-4 | 0 | 0 | 139418.86 | 211108.31 | 134572.1 |
| NFIX | Q14938-6 | 0 | 59394.984 | 0 | 67994.46 | 73534.34 |
| NFKB1 | P19838-2 | 0 | 0 | 82952.61 | 112192.72 | 40608.184 |
| NFKB2 | Q00653-4 | 0 | 0 | 0 | 0 | 0 |
| NFRKB | Q6P4R8-2 | 0 | 0 | 0 | 0 | 0 |
| NFS1 | Q9Y697-2 | 0 | 0 | 61511.54 | 0 | 0 |
| NFU1 | Q9UMS0-3 | 0 | 0 | 0 | 0 | 0 |
| NFXL1 | Q6ZNB6-2 | 0 | 0 | 0 | 0 | 0 |
| NFYA | P23511-2 | 668029.5 | 0 | 0 | 0 | 0 |
| NFYB | P25208 | 0 | 0 | 0 | 0 | 0 |
| NFYC | Q13952-2 | 0 | 0 | 0 | 0 | 0 |
| NGDN | Q8NEJ9-2 | 0 | 0 | 0 | 0 | 0 |
| NGFR | P08138 | 0 | 267002.2 | 154722.64 | 0 | 0 |
| NGFR | P08138-2 | 0 | 0 | 0 | 0 | 0 |
| NGLY1 | Q96IV0-2 | 0 | 0 | 121022.34 | 0 | 0 |
| NHEJ1 | Q9H9Q4-2 | 140354.05 | 0 | 108173.44 | 0 | 0 |
| NHLRC1 | Q6VVB1 | 0 | 0 | 0 | 0 | 0 |
| NHLRC2 | Q8NBF2 | 0 | 0 | 182584.72 | 123806.75 | 0 |
| NHLRC3 | Q5JS37-2 | 0 | 0 | 0 | 0 | 0 |
| NHP2 | Q9NX24 | 123087.67 | 0 | 141932.12 | 0 | 0 |
| NHSL2 | Q5HYW2-2 | 0 | 0 | 0 | 0 | 0 |

| Gene | ID | s1_16 | s2_21 | s2_22 | s2_23 | s3_31 |
| --- | --- | --- | --- | --- | --- | --- |
| NIBAN1 | Q9BZQ8 | 0 | 189660.58 | 120923.17 | 234738.81 | 164066.86 |
| NIBAN2 | Q96TA1-2 | 189522.22 | 337566.9 | 176059.45 | 236040.61 | 149450.62 |
| NID1 | P14543 | 63621.96 | 218050.495 | 289703.02 | 548897.628 | 503788.337 |
| NID2 | Q14112-2 | 358387.91 | 430417.81 | 472597.13 | 687927.605 | 516985.385 |
| NID2 | Q14112 | 203554.72 | 205079.12 | 242106.92 | 358200.9 | 306633.28 |
| NIF3L1 | Q9GZT8-2 | 253767.84 | 0 | 178736.2 | 225958.9 | 132219.12 |
| NIFK | Q9BYG3 | 144419.05 | 0 | 110366.125 | 99495.81 | 0 |
| NIP7 | Q9Y221 | 0 | 0 | 0 | 0 | 0 |
| NIPBL | Q6KC79-2 | 90928.02 | 33981.324 | 179468.582 | 122364.215 | 0 |
| NIPSNAP1 | Q9BPW8 | 849731.6 | 504172.2 | 566424.56 | 327287.25 | 0 |
| NIPSNAP2 | O75323 | 0 | 242209.98 | 208245.98 | 0 | 0 |
| NIPSNAP3A | Q9UFN0 | 374545.1 | 324960.1 | 341801.2 | 509901.75 | 496489 |
| NIPSNAP3B | Q9BS92 | 0 | 0 | 33522.953 | 105044.94 | 98635.17 |
| NISCH | Q9Y2I1-3 | 0 | 0 | 0 | 0 | 0 |
| NIT1 | Q86X76-3 | 72922.41 | 0 | 46019.56 | 85778.055 | 40558.42 |
| NIT2 | Q9NQR4 | 218086.33 | 291388.25 | 201093.5 | 165739.88 | 106559.945 |
| NKAPD1 | Q6ZUT1-2 | 0 | 0 | 0 | 0 | 0 |
| NKIRAS2 | Q9NYR9-2 | 0 | 0 | 0 | 0 | 0 |
| NKRF | O15226-2 | 0 | 0 | 0 | 0 | 0 |
| NLE1 | Q9NVX2 | 0 | 0 | 0 | 0 | 0 |
| NLN | Q9BYT8 | 256498.23 | 0 | 212324.62 | 0 | 113348.16 |
| NLRX1 | Q86UT6 | 0 | 0 | 0 | 0 | 0 |
| NMD3 | Q96D46 | 0 | 0 | 0 | 0 | 0 |
| NME1 | P15531-2 | 216406.174 | 3682259.8 | 1640772.9 | 295828.4 | 0 |
| NME2 | P22392-2 | 195553.19 | 4606030.5 | 1281254.2 | 342183.62 | 167364.19 |
| NME4 | O00746-2 | 0 | 0 | 0 | 0 | 0 |
| NMNAT1 | Q9HAN9 | 0 | 0 | 63554.836 | 0 | 0 |
| NMT1 | P30419-2 | 272085.56 | 153778.86 | 151278.78 | 200040.88 | 150865.94 |
| NMT2 | O60551 | 0 | 0 | 0 | 0 | 0 |
| NNMT | P40261 | 0 | 0 | 0 | 0 | 0 |
| NNT | Q13423 | 62569.188 | 130259.15 | 192253.064 | 123279.2 | 128495.76 |
| NOB1 | Q9ULX3 | 0 | 0 | 0 | 0 | 0 |
| NOC3L | Q8WTT2 | 0 | 0 | 0 | 0 | 0 |
| NOC4L | Q9BVI4 | 0 | 0 | 0 | 0 | 0 |
| NOL10 | Q9BSC4-2 | 0 | 0 | 0 | 0 | 0 |
| NOL11 | Q9H8H0 | 0 | 0 | 0 | 0 | 0 |
| NOL3 | O60936-3 | 0 | 0 | 0 | 0 | 0 |
| NOL3 | O60936-1 | 0 | 0 | 0 | 0 | 0 |
| NOL6 | Q9H6R4-4 | 0 | 0 | 96377.064 | 0 | 0 |
| NOL8 | Q76FK4-4 | 0 | 0 | 0 | 0 | 0 |
| NOL9 | Q5SY16 | 0 | 0 | 71539.37 | 0 | 0 |
| NOLC1 | Q14978-2 | 0 | 0 | 51862.332 | 127667.164 | 84014.31 |
| NOMO1 | Q15155 | 40006.67 | 46429.188 | 60481.66 | 66786.1 | 71068.266 |

| Gene | ID | s1_16 | s2_21 | s2_22 | s2_23 | s3_31 |
|---|---|---|---|---|---|---|
| NOMO2 | Q5JPE7-2 | 129114.75 | 46429.188 | 162335.285 | 204374.21 | 194512.626 |
| NOMO3 | P69849 | 0 | 30618.852 | 0 | 38045.133 | 29872.586 |
| NONO | Q15233 | 2943123.23 | 2116545.2 | 2025515.25 | 1011138.02 | 465911.86 |
| NOP10 | Q9NPE3 | 37602.78 | 0 | 0 | 0 | 0 |
| NOP2 | P46087-2 | 0 | 0 | 0 | 0 | 0 |
| NOP53 | Q9NZM5 | 0 | 0 | 0 | 0 | 0 |
| NOP56 | O00567 | 292382.41 | 741679.8 | 347429.88 | 318505.16 | 253502.17 |
| NOP58 | Q9Y2X3 | 257678.633 | 269961.41 | 214742.4 | 343120.517 | 185302.438 |
| NOP9 | Q86U38 | 0 | 0 | 0 | 0 | 0 |
| NOS1 | P29475-5 | 0 | 0 | 0 | 0 | 0 |
| NOSIP | Q9Y314 | 0 | 0 | 0 | 0 | 0 |
| NOTCH2 | Q04721 | 0 | 0 | 0 | 0 | 0 |
| NOTCH3 | Q9UM47 | 0 | 0 | 0 | 0 | 0 |
| NPC1 | O15118-2 | 0 | 0 | 0 | 0 | 0 |
| NPC2 | P61916-2 | 0 | 0 | 81799.51 | 212701.81 | 190696.73 |
| NPEPL1 | Q8NDH3-2 | 0 | 0 | 0 | 0 | 0 |
| NPEPPS | P55786 | 538397.2 | 1015888.9 | 668052.5 | 645177.7 | 432824.03 |
| NPL | Q9BXD5-2 | 0 | 0 | 0 | 0 | 0 |
| NPLOC4 | Q8TAT6-2 | 280544.9 | 104568.19 | 215276.97 | 261779.19 | 232704.42 |
| NPM1 | P06748-2 | 10701863 | 870673.64 | 6402299.29 | 6117874.14 | 5484450.47 |
| NPM3 | O75607 | 328338.44 | 0 | 106118.836 | 164565.94 | 101360.47 |
| NPR2 | P20594-2 | 0 | 0 | 0 | 0 | 0 |
| NPR3 | P17342-2 | 0 | 0 | 0 | 0 | 0 |
| NPTN | Q9Y639-1 | 0 | 297409.06 | 176281.58 | 0 | 0 |
| NQO2 | P16083 | 491610.16 | 0 | 480436.44 | 0 | 182240.28 |
| NR2F2 | P24468-2 | 145795.36 | 0 | 0 | 0 | 0 |
| NR3C1 | P04150-10 | 0 | 0 | 0 | 0 | 0 |
| NRAP | Q86VF7-2 | 0 | 0 | 0 | 0 | 0 |
| NRAS | P01111 | 161403.11 | 805184.7 | 178798.11 | 265529.88 | 318770.6 |
| NRBP1 | Q9UHY1 | 518298.668 | 113936.73 | 611195.192 | 595975.44 | 366856.134 |
| NRDC | O43847-2 | 73330.33 | 0 | 67938.78 | 126178.96 | 81685.06 |
| NRF1 | Q16656-2 | 0 | 0 | 0 | 0 | 0 |
| NRK | Q7Z2Y5 | 0 | 0 | 0 | 0 | 0 |
| NRM | Q8IXM6 | 0 | 0 | 27956.295 | 0 | 26104.053 |
| NRP1 | O14786 | 0 | 0 | 77460.38 | 205042.56 | 130252.375 |
| NRP2 | O60462-2 | 0 | 0 | 0 | 0 | 0 |
| NRXN1 | P58400-1 | 0 | 0 | 0 | 0 | 0 |
| NSA2 | O95478 | 0 | 0 | 0 | 0 | 48433.086 |
| NSD2 | O96028 | 54872.27 | 0 | 36839.44 | 0 | 0 |
| NSD3 | Q9BZ95-2 | 0 | 0 | 0 | 0 | 0 |
| NSDHL | Q15738 | 0 | 0 | 17960.1 | 0 | 108534.35 |
| NSF | P46459 | 174048.64 | 323187 | 151062.27 | 162503.73 | 145440.2 |
| NSF | P46459-2 | 0 | 0 | 0 | 0 | 0 |

| Gene | ID | s1_16 | s2_21 | s2_22 | s2_23 | s3_31 |
|---|---|---|---|---|---|---|
| NSFL1C | Q9UNZ2-5 | 646453.135 | 310735.8 | 582552.8 | 222768.36 | 161011.39 |
| NSMCE1 | Q8WV22 | 0 | 0 | 0 | 0 | 0 |
| NSMCE2 | Q96MF7 | 0 | 0 | 0 | 0 | 0 |
| NSMCE4A | Q9NXX6 | 0 | 0 | 0 | 0 | 0 |
| NSMCE4A | Q9NXX6-2 | 0 | 0 | 0 | 0 | 0 |
| NSRP1 | Q9H0G5 | 0 | 0 | 0 | 0 | 0 |
| NSUN2 | Q08J23-2 | 320788 | 303401.75 | 221495.67 | 187664.28 | 93888.11 |
| NSUN6 | Q8TEA1 | 0 | 0 | 0 | 0 | 0 |
| NT5C | Q8TCD5 | 0 | 0 | 73795.305 | 129865.37 | 106207.36 |
| NT5C1A | Q9BXI3 | 0 | 0 | 0 | 0 | 0 |
| NT5C2 | P49902 | 0 | 0 | 150931.05 | 255072.86 | 189844.08 |
| NT5C3A | Q9H0P0-1 | 0 | 0 | 0 | 0 | 0 |
| NT5C3B | Q969T7-2 | 0 | 0 | 0 | 0 | 0 |
| NT5DC1 | Q5TFE4 | 0 | 0 | 66636.25 | 129229.65 | 0 |
| NT5DC2 | Q9H857-2 | 282356.28 | 0 | 84854.32 | 0 | 0 |
| NT5DC3 | Q86UY8-2 | 0 | 0 | 0 | 0 | 0 |
| NT5E | P21589 | 0 | 0 | 162944.315 | 170953.12 | 283277.4 |
| NTAN1 | Q96AB6 | 0 | 0 | 0 | 0 | 0 |
| NTHL1 | P78549-2 | 0 | 0 | 0 | 0 | 0 |
| NTM | Q9P121-2 | 0 | 0 | 0 | 108071.586 | 0 |
| NTMT1 | Q9BV86 | 0 | 0 | 86790.56 | 89870.13 | 76990.195 |
| NTPCR | Q9BSD7 | 352367.1 | 0 | 280852.53 | 0 | 0 |
| NUAK1 | O60285 | 0 | 0 | 0 | 0 | 0 |
| NUB1 | Q9Y5A7-2 | 0 | 0 | 0 | 0 | 0 |
| NUBP1 | P53384-2 | 0 | 0 | 229635.88 | 0 | 0 |
| NUBP2 | Q9Y5Y2 | 264293.03 | 0 | 147817.69 | 184408.11 | 144626.34 |
| NUBPL | Q8TB37 | 0 | 0 | 56378.668 | 328402.5 | 0 |
| NUCB1 | Q02818 | 688474.264 | 301684.03 | 1263031 | 517661.8 | 382469.44 |
| NUCB2 | P80303-2 | 230349.5 | 289130.56 | 485168.06 | 441909.62 | 0 |
| NUCKS1 | Q9H1E3 | 0 | 0 | 0 | 0 | 0 |
| NUDC | Q9Y266 | 0 | 360983.03 | 356652.75 | 0 | 0 |
| NUDCD1 | Q96RS6 | 123003.234 | 0 | 74847.1 | 135286.55 | 86494.97 |
| NUDCD1 | Q96RS6-2 | 0 | 0 | 0 | 0 | 0 |
| NUDCD2 | Q8WVJ2 | 0 | 0 | 0 | 0 | 0 |
| NUDCD3 | Q8IVD9 | 80972.36 | 118203.414 | 133889.19 | 0 | 0 |
| NUDT1 | P36639-2 | 155352.75 | 203251.05 | 164103 | 0 | 0 |
| NUDT16 | Q96DE0 | 247264.19 | 0 | 70945.22 | 0 | 192823.66 |
| NUDT16L1 | Q9BRJ7 | 0 | 0 | 0 | 0 | 0 |
| NUDT2 | P50583 | 0 | 0 | 94756.48 | 0 | 0 |
| NUDT21 | O43809 | 636311.305 | 567034.66 | 581730.44 | 243618.13 | 64738.684 |
| NUDT3 | O95989 | 0 | 264736.28 | 291864 | 0 | 0 |
| NUDT4 | Q9NZJ9 | 0 | 0 | 0 | 0 | 0 |
| NUDT4B | A0A024RBG1 | 0 | 0 | 0 | 0 | 0 |

| Gene | ID | s1_16 | s2_21 | s2_22 | s2_23 | s3_31 |
| --- | --- | --- | --- | --- | --- | --- |
| NUDT5 | Q9UKK9 | 761511.2 | 781468.2 | 412679.62 | 463254.84 | 179173.03 |
| NUDT9 | Q9BW91-2 | 0 | 0 | 0 | 0 | 0 |
| NUFIP2 | Q7Z417 | 0 | 0 | 0 | 0 | 0 |
| NUMA1 | Q14980 | 949472.12 | 813279.87 | 658919.33 | 614428.26 | 453187.36 |
| NUMA1 | Q14980-2 | 944622.32 | 804276.48 | 652338.48 | 611519.34 | 452500.79 |
| NUMBL | Q9Y6R0 | 0 | 0 | 0 | 0 | 0 |
| NUP107 | P57740-2 | 0 | 0 | 0 | 0 | 0 |
| NUP107 | P57740 | 0 | 49401.438 | 49577.79 | 49609.855 | 49632.434 |
| NUP133 | Q8WUM0 | 22818.746 | 98076.793 | 192783.573 | 102119.42 | 106186.107 |
| NUP153 | P49790-3 | 0 | 0 | 92068 | 0 | 0 |
| NUP153 | P49790 | 129171.91 | 86043.14 | 72316.38 | 73540.7 | 54469.88 |
| NUP153 | P49790-2 | 0 | 0 | 0 | 0 | 0 |
| NUP155 | O75694 | 0 | 48509.18 | 119350.11 | 43215.125 | 45417.08 |
| NUP160 | Q12769 | 0 | 39481.066 | 46556.453 | 39684.285 | 40412.37 |
| NUP188 | Q5SRE5-2 | 0 | 34206.65 | 37575.312 | 32557.307 | 27366.25 |
| NUP205 | Q92621 | 0 | 98158.74 | 100324.61 | 80263.54 | 74229.836 |
| NUP210 | Q8TEM1 | 0 | 31701.646 | 34863.996 | 36629.473 | 35919.863 |
| NUP214 | P35658-2 | 33969.184 | 86764.6 | 106259.078 | 93836.591 | 73977.44 |
| NUP35 | Q8NFH5-2 | 132961.2 | 225288.8 | 0 | 94818.2 | 63235.996 |
| NUP35 | Q8NFH5 | 0 | 0 | 0 | 0 | 0 |
| NUP37 | Q8NFH4 | 0 | 0 | 0 | 49173.758 | 0 |
| NUP42 | O15504 | 0 | 0 | 0 | 57993.926 | 0 |
| NUP43 | Q8NFH3 | 0 | 0 | 113694.55 | 0 | 0 |
| NUP50 | Q9UKX7-2 | 0 | 0 | 0 | 43125.01 | 0 |
| NUP54 | Q7Z3B4-2 | 0 | 0 | 0 | 0 | 0 |
| NUP54 | Q7Z3B4-3 | 131939.293 | 110961.87 | 87752.91 | 75325.46 | 65020.035 |
| NUP58 | Q9BVL2-2 | 80512.934 | 66699.625 | 58694.816 | 87509.336 | 80232.76 |
| NUP62 | P37198 | 123159.416 | 121514.05 | 157700.948 | 96764.914 | 89513.25 |
| NUP85 | Q9BW27 | 0 | 37518.086 | 43585.574 | 29649.053 | 31649.809 |
| NUP88 | Q99567 | 88494.205 | 0 | 38528.06 | 72090.55 | 62462.965 |
| NUP93 | Q8N1F7 | 0 | 323411.47 | 275751.6 | 416546.82 | 295845.225 |
| NUP98 | P52948-2 | 0 | 0 | 0 | 0 | 0 |
| NUP98 | P52948-5 | 61769.875 | 72400.27 | 107917.485 | 106301.455 | 85330.039 |
| NUTF2 | P61970 | 1053198.801 | 269059.53 | 601302.06 | 708187.56 | 615931.25 |
| NVL | O15381-2 | 0 | 0 | 0 | 0 | 0 |
| NXF1 | Q9UBU9 | 160665.708 | 217793.276 | 115627.29 | 176654.964 | 146734.218 |
| NXN | Q6DKJ4 | 236443.94 | 192353.02 | 184193.2 | 197292.28 | 169985.9 |
| NXT1 | Q9UKK6 | 0 | 0 | 0 | 0 | 0 |
| NYNRIN | Q9P2P1 | 0 | 0 | 0 | 0 | 0 |
| OAT | P04181 | 295033.38 | 0 | 208372.92 | 320825.53 | 284374.66 |
| OAT | P04181-2 | 0 | 0 | 0 | 0 | 0 |
| OBSCN | Q5VST9-3 | 0 | 95297.156 | 110665.056 | 200101.734 | 242176.949 |
| OBSCN | Q5VST9-6 | 0 | 102978.45 | 110411.371 | 206097.394 | 244604.871 |

| Gene | ID | s1_16 | s2_21 | s2_22 | s2_23 | s3_31 |
| --- | --- | ---: | ---: | ---: | ---: | ---: |
| OBSCN | Q5VST9-2 | 0 | 102971.477 | 112520.209 | 140706.77 | 170889.192 |
| OBSL1 | O75147-1 | 0 | 0 | 0 | 0 | 0 |
| OBSL1 | O75147 | 0 | 0 | 0 | 83250.7 | 71348.336 |
| OCIAD1 | Q9NX40 | 47034.676 | 76174.04 | 72313.71 | 82588.51 | 72059.25 |
| OCIAD1 | Q9NX40-2 | 0 | 0 | 0 | 0 | 0 |
| OCIAD2 | Q56VL3 | 0 | 0 | 0 | 0 | 0 |
| ODF2 | Q5BJF6-2 | 0 | 0 | 0 | 0 | 0 |
| ODR4 | Q5SWX8-4 | 0 | 0 | 0 | 0 | 0 |
| OGA | O60502 | 119705.56 | 39079.902 | 246868.66 | 143588.4 | 105628.19 |
| OGA | O60502-4 | 0 | 0 | 0 | 0 | 0 |
| OGDH | Q02218 | 203908.02 | 291141.78 | 311058.56 | 357834.2 | 254368.6 |
| OGFOD1 | Q8N543-2 | 129864.65 | 0 | 0 | 0 | 0 |
| OGFOD3 | Q6PK18-2 | 0 | 0 | 0 | 0 | 0 |
| OGFR | Q9NZT2-2 | 0 | 0 | 0 | 0 | 0 |
| OGN | P20774 | 268392.91 | 554085.169 | 752177.912 | 1883123.4 | 2192800.2 |
| OGT | O15294 | 29681.523 | 94261.22 | 168863.19 | 42947.523 | 58809.76 |
| OLA1 | Q9NTK5 | 701367.41 | 253163.03 | 256848.62 | 495527.72 | 391108.25 |
| OLA1 | Q9NTK5-3 | 0 | 0 | 0 | 0 | 0 |
| OLFM4 | Q6UX06 | 0 | 0 | 0 | 0 | 0 |
| OLFML1 | Q6UWY5 | 0 | 0 | 0 | 0 | 0 |
| OLFML3 | Q9NRN5-2 | 245865.6 | 541540.2 | 314355.367 | 295349.814 | 146862.048 |
| OMA1 | Q96E52 | 0 | 0 | 0 | 0 | 0 |
| OMD | Q99983 | 0 | 0 | 0 | 0 | 0 |
| OPA1 | O60313-10 | 30321.02 | 0 | 86016.57 | 60993.543 | 67281.76 |
| OPLAH | O14841 | 0 | 0 | 59861.902 | 0 | 0 |
| OPTN | Q96CV9-2 | 0 | 0 | 0 | 0 | 0 |
| OR52P1P | Q8NH57 | 0 | 0 | 0 | 0 | 0 |
| ORC2 | Q13416 | 0 | 0 | 0 | 0 | 0 |
| ORC4 | O43929-2 | 0 | 0 | 0 | 0 | 0 |
| ORM1 | P02763 | 0 | 0 | 0 | 0 | 0 |
| ORM2 | P19652 | 0 | 0 | 0 | 0 | 0 |
| ORMDL1 | Q9P0S3 | 0 | 0 | 0 | 0 | 0 |
| ORMDL2 | Q53FV1 | 0 | 0 | 0 | 0 | 0 |
| ORMDL3 | Q8N138-4 | 0 | 0 | 35957.895 | 0 | 0 |
| OS9 | Q13438-2 | 14376.238 | 0 | 0 | 0 | 49237.234 |
| OSBP | P22059 | 0 | 193942.27 | 195640.86 | 170179.97 | 0 |
| OSBPL11 | Q9BXB4 | 0 | 0 | 0 | 0 | 0 |
| OSBPL1A | Q9BXW6 | 0 | 0 | 88384.75 | 112280.805 | 108016.94 |
| OSBPL6 | Q9BZF3-2 | 0 | 0 | 0 | 0 | 0 |
| OSBPL8 | Q9BZF1-2 | 0 | 31434.473 | 39113.47 | 0 | 0 |
| OSBPL9 | Q96SU4-2 | 0 | 0 | 0 | 0 | 0 |
| OSGEP | Q9NPF4 | 0 | 0 | 101665.125 | 0 | 0 |
| OSMR | Q99650 | 0 | 0 | 0 | 0 | 0 |

| Gene | ID | s1_16 | s2_21 | s2_22 | s2_23 | s3_31 |
|---|---|---|---|---|---|---|
| OSR1 | Q8TAX0 | 0 | 0 | 0 | 0 | 0 |
| OST4 | P0C6T2 | 0 | 0 | 0 | 0 | 0 |
| OSTC | Q9NRP0-2 | 0 | 0 | 0 | 0 | 0 |
| OSTF1 | Q92882 | 219804.25 | 0 | 259772.6 | 157857.73 | 110936.23 |
| OTOG | Q6ZRI0 | 0 | 0 | 0 | 0 | 0 |
| OTUB1 | Q96FW1 | 535142.367 | 232876.44 | 462004.7 | 337706.12 | 210628.98 |
| OTUD4 | Q01804 | 0 | 0 | 0 | 0 | 0 |
| OTUD4 | Q01804-3 | 0 | 0 | 0 | 0 | 58255.9 |
| OTUD6B | Q8N6M0-2 | 0 | 0 | 0 | 0 | 0 |
| OTUD7B | Q6GQQ9-2 | 0 | 0 | 0 | 0 | 0 |
| OTULIN | Q96BN8 | 0 | 0 | 0 | 0 | 0 |
| OXCT1 | P55809 | 314317.97 | 219575.38 | 214372.2 | 245459.16 | 185025.16 |
| OXR1 | Q8N573-2 | 0 | 0 | 119504.54 | 0 | 0 |
| OXSM | Q9NWU1 | 0 | 0 | 52019.78 | 0 | 0 |
| OXSR1 | O95747 | 291729.03 | 298415.2 | 302633.78 | 260183.66 | 245988.23 |
| P3H1 | Q32P28 | 217074.086 | 381219.35 | 418904.28 | 311885.3 | 231650.95 |
| P3H1 | Q32P28-3 | 0 | 0 | 0 | 0 | 0 |
| P3H2 | Q8IVL5-2 | 0 | 0 | 116244.336 | 113828.195 | 0 |
| P3H3 | Q8IVL6 | 24816.115 | 228815.98 | 162188.69 | 336778.36 | 236837.9 |
| P3H4 | Q92791 | 0 | 139250.33 | 259342.62 | 370319.88 | 0 |
| P4HA1 | P13674 | 793585.34 | 469539.45 | 492366.79 | 704477.66 | 358149.71 |
| P4HA1 | P13674-2 | 0 | 0 | 0 | 0 | 0 |
| P4HA2 | O15460-2 | 183873.83 | 325561.47 | 99470.29 | 187797.69 | 115258.49 |
| P4HB | P07237 | 1495141.175 | 1579081.93 | 2788731.27 | 2005319.01 | 868678.634 |
| PA2G4 | Q9UQ80 | 1154788.666 | 407525.75 | 892514.9 | 736972.1 | 526516.25 |
| PABPC1 | P11940 | 1161914.1 | 1277227 | 1395278.2 | 909866.14 | 407071.5 |
| PABPC4 | Q13310-2 | 674978.78 | 532973.25 | 901870 | 638870.29 | 421784.888 |
| PABPN1 | Q86U42-2 | 804021.92 | 396172.72 | 548127.9 | 443249.25 | 269601.4 |
| PACS1 | Q6VY07-2 | 0 | 0 | 0 | 0 | 0 |
| PACS2 | Q86VP3-2 | 0 | 0 | 0 | 0 | 0 |
| PACSIN2 | Q9UNF0-2 | 182137.75 | 625625.6 | 231397.53 | 120079.32 | 62981.824 |
| PACSIN3 | Q9UKS6 | 0 | 164125.27 | 190072.19 | 266038.8 | 178665.62 |
| PADI2 | Q9Y2J8 | 0 | 0 | 0 | 205097.95 | 170456.66 |
| PADI4 | Q9UM07 | 0 | 0 | 0 | 0 | 0 |
| PAEP | P09466-2 | 0 | 0 | 0 | 151420.88 | 402474.85 |
| PAF1 | Q8N7H5-3 | 49698.35 | 0 | 127592.86 | 0 | 0 |
| PAFAH1B1 | P43034 | 302764.94 | 773537.75 | 485992.72 | 175011.56 | 51452.918 |
| PAFAH1B2 | P68402 | 1187560.234 | 393218.7 | 1105637.9 | 757389.06 | 848676.5 |
| PAFAH1B3 | Q15102 | 301568.53 | 753848.7 | 299341.16 | 153625.5 | 0 |
| PAICS | P22234 | 787527.146 | 269268.9 | 260839.42 | 491486.324 | 339147.57 |
| PAICS | P22234-2 | 0 | 0 | 0 | 0 | 0 |
| PAIP1 | Q9H074-2 | 124400.62 | 752908.9 | 184437.94 | 228097.72 | 116551.63 |
| PAIP1 | Q9H074 | 0 | 0 | 0 | 0 | 0 |

| Gene | ID | s1_16 | s2_21 | s2_22 | s2_23 | s3_31 |
|---|---|---|---|---|---|---|
| PAK1 | Q13153-2 | 565398.483 | 253331.95 | 571183.4 | 299777.22 | 125131.42 |
| PAK1IP1 | Q9NWT1 | 209295.45 | 0 | 79744.516 | 159189.56 | 0 |
| PAK2 | Q13177 | 735091.588 | 426759.88 | 516068.8 | 426151.22 | 242160.58 |
| PALD1 | Q9ULE6 | 0 | 0 | 0 | 0 | 0 |
| PALLD | Q8WX93-3 | 0 | 0 | 169594.02 | 191337.89 | 89342.07 |
| PALLD | Q8WX93 | 61940.613 | 52645.332 | 0 | 103133.49 | 92240.41 |
| PALLD | Q8WX93-9 | 118925.23 | 123298.33 | 0 | 82068.74 | 72470.9 |
| PALM | O75781-2 | 96364.766 | 207737.28 | 224036.08 | 0 | 0 |
| PALM2 | Q8IXS6-2 | 221730.148 | 110947.56 | 136606.22 | 222888.69 | 160973.324 |
| PALMD | Q9NP74-2 | 0 | 0 | 0 | 65076.793 | 163843.877 |
| PAN2 | Q504Q3-2 | 0 | 0 | 0 | 0 | 0 |
| PANK2 | Q9BZ23-3 | 0 | 0 | 0 | 0 | 0 |
| PANK4 | Q9NVE7 | 0 | 0 | 85843.73 | 0 | 0 |
| PANX1 | Q96RD7-2 | 0 | 0 | 0 | 0 | 0 |
| PANX3 | Q96QZ0 | 0 | 30215.854 | 36237.61 | 0 | 0 |
| PAPOLA | P51003 | 181693.34 | 0 | 107982.99 | 130777.36 | 89972.72 |
| PAPSS1 | O43252 | 644995.123 | 368003.62 | 291308.66 | 299717.47 | 0 |
| PAPSS2 | O95340-2 | 190550.52 | 270164.9 | 497142.25 | 255320 | 0 |
| PARD3 | Q8TEW0-2 | 0 | 0 | 82362.85 | 0 | 0 |
| PARK7 | Q99497 | 3230278.67 | 1379398.2 | 1914732.8 | 2775156.2 | 2707797.2 |
| PARL | Q9H300-2 | 0 | 0 | 0 | 0 | 0 |
| PARN | O95453-2 | 0 | 0 | 0 | 0 | 0 |
| PARP1 | P09874 | 1228424.535 | 467428.4 | 772633.4 | 573831.44 | 329237.38 |
| PARP2 | Q9UGN5-2 | 0 | 0 | 0 | 0 | 0 |
| PARS2 | Q7L3T8 | 0 | 0 | 0 | 0 | 0 |
| PARVA | Q9NVD7 | 125349.35 | 599938.75 | 289739.88 | 141508.92 | 0 |
| PATZ1 | Q9HBE1-2 | 32869.13 | 0 | 0 | 0 | 0 |
| PAXBP1 | Q9Y5B6-2 | 0 | 0 | 0 | 0 | 0 |
| PAXX | Q9BUH6 | 0 | 0 | 160673.2 | 0 | 0 |
| PBDC1 | Q9BVG4 | 577381.074 | 141253.47 | 314791.06 | 259290.73 | 145267 |
| PBRM1 | Q86U86-2 | 23316.941 | 0 | 51498.13 | 0 | 58459.098 |
| PBX1 | P40424-2 | 0 | 0 | 0 | 0 | 0 |
| PBX2 | P40425 | 0 | 0 | 0 | 0 | 0 |
| PBXIP1 | Q96AQ6 | 0 | 0 | 105412.586 | 127489.1 | 217495.177 |
| PC | P11498 | 0 | 0 | 107111.49 | 0 | 0 |
| PCBD1 | P61457 | 0 | 0 | 0 | 0 | 0 |
| PCBD2 | Q9H0N5 | 0 | 0 | 0 | 0 | 0 |
| PCBP1 | Q15365 | 1642553.842 | 878683.4 | 1665271.985 | 1130844.63 | 711391.878 |
| PCBP2 | Q15366-2 | 1362285.59 | 1118529.6 | 1409048.1 | 794747.5 | 409990.75 |
| PCBP2 | Q15366-3 | 1569823.05 | 1238421.914 | 1449884.7 | 893718.02 | 492012.414 |
| PCBP3 | P57721-4 | 1048240.4 | 1156199.43 | 1476795.66 | 676316.386 | 318015.285 |
| PCBP3 | P57721-2 | 0 | 0 | 0 | 0 | 0 |
| PCBP4 | P57723 | 0 | 0 | 0 | 0 | 0 |

| Gene | ID | s1_16 | s2_21 | s2_22 | s2_23 | s3_31 |
| --- | --- | --- | --- | --- | --- | --- |
| PCCA | P05165-2 | 0 | 0 | 84117.2 | 83680.78 | 0 |
| PCCB | P05166 | 178138.67 | 0 | 98131.59 | 215487.48 | 135146.83 |
| PCCB | P05166-2 | 0 | 0 | 0 | 0 | 0 |
| PCDH11X | Q9BZA7-6 | 0 | 0 | 0 | 0 | 0 |
| PCDH7 | O60245-2 | 0 | 0 | 0 | 0 | 0 |
| PCDHGA2 | Q9Y5H1 | 0 | 0 | 0 | 0 | 0 |
| PCDHGC3 | Q9UN70 | 0 | 0 | 0 | 0 | 0 |
| PCDHGC3 | Q9UN70-2 | 0 | 0 | 0 | 0 | 0 |
| PCF11 | O94913 | 0 | 0 | 0 | 0 | 0 |
| PCID2 | Q5JVF3-3 | 0 | 0 | 0 | 0 | 0 |
| PCID2 | Q5JVF3-2 | 0 | 0 | 0 | 0 | 0 |
| PCIF1 | Q9H4Z3 | 0 | 0 | 0 | 0 | 0 |
| PCK2 | Q16822-3 | 0 | 0 | 0 | 0 | 0 |
| PCM1 | Q15154-5 | 0 | 0 | 0 | 48781.45 | 40305.2 |
| PCMT1 | P22061-2 | 867007.49 | 719200.526 | 486662.62 | 662898.823 | 399723.6 |
| PCNA | P12004 | 2025424.47 | 699791.2 | 1119097 | 1021819.5 | 575406.56 |
| PCNP | Q8WW12 | 0 | 192278.25 | 168028.52 | 0 | 0 |
| PCNP | Q8WW12-2 | 0 | 0 | 0 | 0 | 0 |
| PCNT | O95613-2 | 0 | 0 | 0 | 0 | 0 |
| PCNX2 | A6NKB5 | 0 | 0 | 0 | 0 | 0 |
| PCNX3 | Q9H6A9 | 0 | 0 | 0 | 0 | 0 |
| PCOLCE | Q15113 | 452817.31 | 554044.75 | 588452 | 625216.1 | 226513.16 |
| PCYOX1 | Q9UHG3 | 335634.8 | 275555.72 | 413377.34 | 371106.72 | 261383.69 |
| PCYOX1L | Q8NBM8 | 0 | 0 | 0 | 0 | 0 |
| PCYT1A | P49585 | 33547.535 | 0 | 119272.33 | 190476.27 | 116118.49 |
| PCYT2 | Q99447-3 | 83208.08 | 0 | 0 | 0 | 0 |
| PDAP1 | Q13442 | 0 | 0 | 202306.89 | 0 | 0 |
| PDCD10 | Q9BUL8 | 326919.03 | 156194.94 | 101290.37 | 0 | 0 |
| PDCD11 | Q14690 | 0 | 0 | 127463.33 | 187375.95 | 114094.195 |
| PDCD4 | Q53EL6-2 | 568907.06 | 533325.06 | 672660 | 598425.25 | 464048.75 |
| PDCD5 | O14737 | 0 | 0 | 0 | 0 | 0 |
| PDCD6 | O75340 | 302291.88 | 479601.2 | 247561.28 | 234332.62 | 305625.5 |
| PDCD6 | O75340-2 | 0 | 0 | 0 | 49082.504 | 60192.617 |
| PDCD6IP | Q8WUM4-2 | 257360.221 | 290194.183 | 390433.169 | 419858.61 | 413672.87 |
| PDCL3 | Q9H2J4 | 171599.42 | 0 | 122230.23 | 133483.02 | 47444.895 |
| PDE12 | Q6L8Q7-2 | 189887.39 | 0 | 138314.52 | 172933.1 | 115313.63 |
| PDE6D | O43924 | 0 | 0 | 0 | 0 | 0 |
| PDF | Q9HBH1 | 0 | 0 | 0 | 0 | 0 |
| PDGFRA | P16234 | 0 | 0 | 0 | 0 | 0 |
| PDGFRB | P09619 | 146296.58 | 0 | 196572.668 | 134838.48 | 0 |
| PDHA1 | P08559-4 | 434515.33 | 163414.83 | 322939.25 | 395249.8 | 405220.94 |
| PDHA1 | P08559-2 | 0 | 0 | 0 | 0 | 0 |
| PDHB | P11177-2 | 840001.314 | 922376.505 | 930686.94 | 291402.38 | 189629.97 |

| Gene | ID | s1_16 | s2_21 | s2_22 | s2_23 | s3_31 |
| --- | --- | --- | --- | --- | --- | --- |
| PDHX | O00330-3 | 105524.375 | 0 | 183134.7 | 85762.67 | 0 |
| PDHX | O00330-2 | 0 | 0 | 0 | 0 | 0 |
| PDIA3 | P30101 | 4389821.47 | 1677770.35 | 4052864.76 | 3075195.605 | 2770896.016 |
| PDIA4 | P13667 | 2776822.52 | 1596971.745 | 2813905.8 | 2006683.345 | 1428130.6 |
| PDIA5 | Q14554 | 0 | 337707.38 | 167956.34 | 234395.44 | 213880.28 |
| PDIA6 | Q15084-2 | 1997740.62 | 826262.386 | 2346363 | 1920449.03 | 1363403.9 |
| PDK1 | Q15118-2 | 0 | 0 | 0 | 0 | 0 |
| PDK2 | Q15119-2 | 0 | 0 | 0 | 0 | 0 |
| PDK4 | Q16654 | 0 | 0 | 0 | 0 | 0 |
| PDLIM1 | O00151 | 0 | 0 | 108862.72 | 206402.55 | 187750.05 |
| PDLIM2 | Q96JY6-5 | 0 | 0 | 0 | 0 | 0 |
| PDLIM3 | Q53GG5 | 49449.832 | 478806.36 | 492752.56 | 1162736.12 | 907305.8 |
| PDLIM3 | Q53GG5-2 | 48479.3 | 508078.41 | 495297.86 | 1157177.03 | 926862.02 |
| PDLIM4 | P50479 | 65237.152 | 81863.945 | 0 | 86947.14 | 0 |
| PDLIM5 | Q96HC4 | 0 | 813612.46 | 745315.92 | 897480.02 | 1008736.75 |
| PDLIM5 | Q96HC4-2 | 0 | 86814.56 | 728981.04 | 1002491.28 | 1025740.04 |
| PDLIM5 | Q96HC4-3 | 0 | 86814.56 | 737597.73 | 911127.5 | 1019677.22 |
| PDLIM5 | Q96HC4-4 | 0 | 86814.56 | 742419.58 | 996520.33 | 1025442.99 |
| PDLIM5 | Q96HC4-6 | 0 | 86814.56 | 132713.48 | 187608.08 | 230893.89 |
| PDLIM7 | Q9NR12-2 | 99819.836 | 101302.63 | 72914.69 | 0 | 0 |
| PDLIM7 | Q9NR12-6 | 0 | 0 | 76277.45 | 0 | 0 |
| PDLIM7 | Q9NR12-4 | 0 | 0 | 0 | 0 | 0 |
| PDP1 | Q9P0J1-2 | 0 | 0 | 0 | 0 | 0 |
| PDPK1 | O15530-2 | 0 | 0 | 0 | 0 | 0 |
| PDPR | Q8NCN5 | 190861.6 | 0 | 163134.39 | 165221.98 | 119184.31 |
| PDRG1 | Q9NUG6 | 0 | 0 | 0 | 0 | 0 |
| PDS5A | Q29RF7 | 116033.61 | 0 | 101376.72 | 107451.26 | 56156.152 |
| PDS5B | Q9NTI5 | 234676.77 | 106291.234 | 259885.84 | 226985.06 | 71956.18 |
| PDS5B | Q9NTI5-2 | 0 | 0 | 0 | 0 | 0 |
| PDXDC1 | Q6P996-3 | 0 | 0 | 160001.02 | 172004.98 | 0 |
| PDXDC2P | Q6P474 | 0 | 0 | 0 | 0 | 0 |
| PDXK | O00764 | 461422.62 | 67467.38 | 165814.42 | 408697.88 | 263459.25 |
| PDXK | O00764-2 | 0 | 0 | 0 | 0 | 0 |
| PDXP | Q96GD0 | 136820.83 | 0 | 68968.945 | 0 | 0 |
| PDZRN3 | Q9UPQ7 | 0 | 0 | 0 | 0 | 49121.32 |
| PEA15 | Q15121 | 146813.53 | 0 | 167036.11 | 168024.89 | 117525.45 |
| PEA15 | Q15121-2 | 0 | 0 | 0 | 0 | 0 |
| PEBP1 | P30086 | 2990061.595 | 7958498 | 5801939.5 | 1730668.5 | 435344.28 |
| PECAM1 | P16284-2 | 0 | 0 | 112317.24 | 244881.72 | 164632.25 |
| PEF1 | Q9UBV8 | 206483.643 | 60877.207 | 115909.85 | 253022.34 | 135515.5 |
| PEG10 | Q86TG7 | 72061.18 | 510816.72 | 256867.47 | 181096.9 | 0 |
| PEG3 | Q9GZU2-2 | 0 | 0 | 0 | 0 | 0 |
| PELO | Q9BRX2 | 0 | 0 | 0 | 0 | 0 |

| Gene | ID | s1_16 | s2_21 | s2_22 | s2_23 | s3_31 |
| --- | --- | --- | --- | --- | --- | --- |
| PELP1 | Q8IZL8 | 222823.137 | 52539.047 | 157154.63 | 244426.507 | 133821.543 |
| PEPD | P12955-3 | 0 | 141250.67 | 156757.56 | 110814.984 | 106158.625 |
| PERM1 | Q5SV97 | 0 | 0 | 0 | 0 | 0 |
| PERM1 | Q5SV97-3 | 0 | 0 | 0 | 0 | 0 |
| PERP | Q96FX8 | 0 | 0 | 0 | 0 | 0 |
| PES1 | O00541 | 0 | 0 | 0 | 0 | 0 |
| PET117 | Q6UWS5 | 0 | 0 | 0 | 0 | 0 |
| PEX11B | O96011-2 | 0 | 0 | 0 | 0 | 0 |
| PEX19 | P40855 | 0 | 0 | 0 | 0 | 0 |
| PEX5 | P50542-3 | 0 | 0 | 0 | 0 | 0 |
| PFAS | O15067 | 430006.75 | 673302.94 | 379140.34 | 456778.53 | 310369.06 |
| PFDN1 | O60925 | 0 | 0 | 0 | 0 | 0 |
| PFDN2 | Q9UHV9 | 287147.22 | 727404.44 | 207933.86 | 265422.4 | 0 |
| PFDN4 | Q9NQP4 | 219436.6 | 369953.53 | 265037.03 | 149875.06 | 72362.49 |
| PFDN5 | Q99471 | 259194.84 | 0 | 74803.03 | 223067 | 248400.11 |
| PFDN6 | O15212 | 0 | 0 | 0 | 0 | 0 |
| PFKFB1 | P16118-2 | 0 | 0 | 0 | 0 | 0 |
| PFKL | P17858 | 143348.14 | 436987.4 | 228537.52 | 233710.81 | 48638.21 |
| PFKM | P08237-3 | 353373.3 | 845058.7 | 576999.75 | 613802.9 | 304956.16 |
| PFKM | P08237-2 | 75523.49 | 0 | 0 | 0 | 49796.88 |
| PFKP | Q01813 | 0 | 424392.75 | 217792.33 | 251426.27 | 43067.453 |
| PFN1 | P07737 | 10882219.85 | 3889927.88 | 8086242.65 | 8770555.98 | 7342798.79 |
| PFN2 | P35080 | 819846.6 | 1011887.1 | 812784.94 | 453259.06 | 176065.52 |
| PFN2 | P35080-2 | 959804.99 | 999000.188 | 870155.25 | 511858.693 | 236953.49 |
| PGAM1 | P18669 | 1639704.34 | 1821890 | 1455891.2 | 1006908.3 | 712371.7 |
| PGAM2 | P15259 | 967837.87 | 2108150 | 3805050.2 | 422808.7 | 224710.42 |
| PGAM5 | Q96HS1 | 0 | 0 | 0 | 0 | 0 |
| PGAM5 | Q96HS1-2 | 0 | 0 | 0 | 0 | 0 |
| PGAP1 | Q75T13-2 | 0 | 0 | 0 | 0 | 0 |
| PGAP1 | Q75T13 | 0 | 31819.963 | 51623.777 | 0 | 0 |
| PGD | P52209-2 | 1568834.148 | 222226.52 | 1085300.4 | 1460831.4 | 1215444.4 |
| PGK1 | P00558 | 6203406.62 | 6951903.74 | 10180845.01 | 4777956.555 | 1827111.238 |
| PGK1 | P00558-2 | 86933.46 | 0 | 0 | 0 | 0 |
| PGK2 | P07205 | 1914943.71 | 3818945.895 | 5419335 | 1461452.2 | 212885.27 |
| PGLS | O95336 | 537793 | 98717.36 | 533252.75 | 667017 | 938485.5 |
| PGLYRP2 | Q96PD5-2 | 0 | 0 | 0 | 0 | 0 |
| PGM1 | P36871 | 425628.16 | 1850044.5 | 386836.72 | 483058.47 | 292655.72 |
| PGM1 | P36871-2 | 425610.4 | 1701121.9 | 436702.38 | 494876.9 | 273256.75 |
| PGM2 | Q96G03 | 241600.6 | 468849.72 | 234838.72 | 194153.83 | 181088.58 |
| PGM3 | O95394-4 | 200633.27 | 519328.9 | 202920.28 | 222777.06 | 185120.55 |
| PGM3 | O95394-3 | 0 | 0 | 0 | 0 | 0 |
| PGM5 | Q15124 | 0 | 109538.34 | 66424.39 | 123671.3 | 112694.67 |
| PGM5 | Q15124-2 | 0 | 0 | 0 | 0 | 0 |

| Gene | ID | s1_16 | s2_21 | s2_22 | s2_23 | s3_31 |
|---|---|---|---|---|---|---|
| PGP | A6NDG6 | 142871.67 | 0 | 126836.586 | 169804.77 | 104468.42 |
| PGPEP1 | Q9NXJ5 | 0 | 0 | 0 | 0 | 0 |
| PGRMC1 | O00264 | 98316.32 | 885245.6 | 1493540.84 | 292402.25 | 0 |
| PGRMC2 | O15173-2 | 227763.38 | 675834.9 | 666330.13 | 156857.58 | 121998.516 |
| PHACTR4 | Q8IZ21-2 | 0 | 0 | 0 | 0 | 0 |
| PHAX | Q9H814 | 0 | 0 | 0 | 0 | 0 |
| PHB | P35232 | 688289.23 | 337225.112 | 386986.156 | 432158.623 | 443267.66 |
| PHB2 | Q99623 | 761124.23 | 310311.66 | 456262.655 | 302319.163 | 392269.16 |
| PHC1 | P78364 | 50885.523 | 0 | 0 | 0 | 0 |
| PHC2 | Q8IXK0-2 | 0 | 0 | 0 | 0 | 0 |
| PHF10 | Q8WUB8-2 | 157200.006 | 0 | 95864.38 | 124483.697 | 0 |
| PHF14 | O94880 | 0 | 0 | 0 | 0 | 0 |
| PHF2 | O75151 | 0 | 0 | 105701.43 | 0 | 0 |
| PHF20L1 | A8MW92-2 | 0 | 0 | 0 | 0 | 0 |
| PHF21A | Q96BD5-2 | 0 | 0 | 0 | 0 | 0 |
| PHF23 | Q9BUL5-4 | 0 | 0 | 0 | 0 | 0 |
| PHF3 | Q92576-2 | 0 | 0 | 0 | 0 | 0 |
| PHF5A | Q7RTV0 | 0 | 246291.16 | 164902.23 | 0 | 0 |
| PHF6 | Q8IWS0-3 | 259074.044 | 0 | 200803.44 | 0 | 0 |
| PHF8 | Q9UPP1-2 | 0 | 0 | 0 | 0 | 0 |
| PHGDH | O43175 | 958752.685 | 1186599.51 | 1133984.14 | 740330.366 | 517356.99 |
| PHIP | Q8WWQ0 | 0 | 0 | 39045.457 | 0 | 0 |
| PHKA1 | P46020-2 | 0 | 0 | 0 | 0 | 0 |
| PHKA2 | P46019 | 0 | 0 | 0 | 0 | 0 |
| PHKB | Q93100-3 | 0 | 0 | 0 | 0 | 0 |
| PHKG1 | Q16816-2 | 0 | 0 | 0 | 0 | 0 |
| PHLDB1 | Q86UU1-2 | 0 | 65502.777 | 38828.344 | 59336.758 | 0 |
| PHLDB2 | Q86SQ0-2 | 0 | 0 | 0 | 0 | 0 |
| PHLDB2 | Q86SQ0 | 0 | 0 | 0 | 0 | 0 |
| PHPT1 | Q9NRX4 | 284024.34 | 191542.9 | 259654.14 | 224421.33 | 329584.44 |
| PHPT1 | Q9NRX4-2 | 0 | 0 | 0 | 0 | 0 |
| PHYHD1 | Q5SRE7-3 | 0 | 0 | 0 | 0 | 0 |
| PHYKPL | Q8IUZ5-3 | 0 | 0 | 0 | 0 | 0 |
| PI16 | Q6UXB8-2 | 0 | 0 | 0 | 0 | 66636.52 |
| PI4KB | Q9UBF8-2 | 0 | 0 | 0 | 0 | 0 |
| PIAS1 | O75925-2 | 0 | 0 | 0 | 0 | 0 |
| PIAS2 | O75928-2 | 0 | 0 | 0 | 0 | 0 |
| PICALM | Q13492-2 | 311860.778 | 200624.34 | 555714.525 | 508853.134 | 470783.47 |
| PIEZO2 | Q9H5I5-2 | 0 | 0 | 0 | 0 | 0 |
| PIGK | Q92643 | 0 | 17592.127 | 28252.254 | 20055.877 | 0 |
| PIGN | O95427 | 0 | 0 | 0 | 0 | 0 |
| PIGQ | Q9BRB3-2 | 0 | 0 | 25022.29 | 0 | 0 |
| PIGR | P01833 | 0 | 19782.736 | 0 | 0 | 0 |

| Gene | ID | s1_16 | s2_21 | s2_22 | s2_23 | s3_31 |
|---|---|---|---|---|---|---|
| PIGS | Q96S52-2 | 0 | 28935.99 | 33143.203 | 28252.89 | 24806.06 |
| PIGT | Q969N2-2 | 0 | 0 | 0 | 0 | 0 |
| PIGT | Q969N2-5 | 0 | 12062.213 | 0 | 33584.617 | 0 |
| PIGU | Q9H490-2 | 0 | 0 | 97984.445 | 0 | 0 |
| PIGW | Q7Z7B1 | 0 | 0 | 0 | 0 | 0 |
| PIGX | Q8TBF5-2 | 0 | 0 | 0 | 0 | 0 |
| PIH1D1 | Q9NWS0 | 0 | 0 | 0 | 0 | 0 |
| PIK3R1 | P27986-4 | 0 | 0 | 0 | 0 | 0 |
| PIK3R4 | Q99570 | 0 | 0 | 0 | 0 | 0 |
| PIN1 | Q13526 | 731922.807 | 521542.75 | 580161.8 | 507842.78 | 238689.17 |
| PIN4 | Q9Y237-2 | 415914.56 | 0 | 272439.28 | 0 | 0 |
| PIP | P12273 | 312506.895 | 0 | 0 | 0 | 0 |
| PIP4K2A | P48426-2 | 0 | 0 | 77284.88 | 140425.8 | 120172.86 |
| PIP4K2B | P78356 | 282788.47 | 168437.47 | 186891.8 | 208217.64 | 125681.15 |
| PIP4K2C | Q8TBX8-3 | 122316.07 | 0 | 73798.86 | 108448.72 | 0 |
| PIP5K1A | Q99755-4 | 0 | 0 | 0 | 0 | 0 |
| PIPSL | A2A3N6 | 0 | 0 | 0 | 0 | 0 |
| PIR | O00625 | 0 | 0 | 0 | 0 | 0 |
| PITHD1 | Q9GZP4-2 | 227611.7 | 0 | 158551.47 | 0 | 331430.28 |
| PITPNA | Q00169 | 513630.003 | 0 | 501950.5 | 426840.7 | 339108.56 |
| PITPNB | P48739-3 | 255276.83 | 115187.48 | 337697.12 | 334594.56 | 160088.27 |
| PITPNB | P48739-2 | 28847.338 | 0 | 0 | 0 | 0 |
| PITRM1 | Q5JRX3-2 | 0 | 0 | 221908.48 | 214967.58 | 200098.4 |
| PITX1 | P78337 | 0 | 0 | 0 | 0 | 0 |
| PITX2 | Q99697-2 | 0 | 0 | 0 | 0 | 0 |
| PITX3 | O75364 | 0 | 0 | 0 | 0 | 0 |
| PJA2 | O43164-2 | 0 | 0 | 0 | 0 | 0 |
| PKD2 | Q13563-3 | 0 | 0 | 37836.926 | 0 | 0 |
| PKHD1L1 | Q86WI1 | 0 | 0 | 0 | 0 | 0 |
| PKIA | P61925 | 0 | 0 | 0 | 0 | 0 |
| PKLR | P30613-2 | 0 | 0 | 156756.23 | 526839.5 | 277091.03 |
| PKLR | P30613 | 0 | 0 | 0 | 0 | 0 |
| PKM | P14618 | 8506200.41 | 4265951.916 | 7216750.046 | 8185712.23 | 6057030.47 |
| PKM | P14618-2 | 6717521.94 | 3498822.66 | 5731116.89 | 6434851.569 | 4206541.18 |
| PKN1 | Q16512-2 | 0 | 0 | 0 | 0 | 0 |
| PKN2 | Q16513-2 | 0 | 0 | 0 | 0 | 0 |
| PKNOX1 | P55347-2 | 0 | 0 | 0 | 0 | 0 |
| PKNOX2 | Q96KN3 | 0 | 0 | 0 | 0 | 0 |
| PKP1 | Q13835-2 | 0 | 0 | 0 | 59394.973 | 179713.07 |
| PKP2 | Q99959-2 | 0 | 0 | 0 | 0 | 0 |
| PKP3 | Q9Y446-2 | 0 | 0 | 0 | 0 | 0 |
| PLA2G15 | Q8NCC3 | 0 | 0 | 0 | 0 | 0 |
| PLA2G4B | P0C869-6 | 0 | 0 | 0 | 0 | 0 |

| Gene | ID | s1_16 | s2_21 | s2_22 | s2_23 | s3_31 |
|---|---|---|---|---|---|---|
| PLA2G4D | Q86XP0 | 0 | 0 | 0 | 0 | 0 |
| PLAA | Q9Y263 | 111497.945 | 90414.34 | 117986.48 | 150798.33 | 125585.125 |
| PLAG1 | Q6DJT9-2 | 0 | 0 | 0 | 0 | 0 |
| PLAG1 | Q6DJT9 | 0 | 0 | 0 | 0 | 0 |
| PLBD1 | Q6P4A8 | 0 | 0 | 0 | 0 | 0 |
| PLCB3 | Q01970-2 | 0 | 0 | 85696.4 | 69925.83 | 0 |
| PLCD1 | P51178 | 89870.4 | 0 | 79807.586 | 107836.47 | 101017.7 |
| PLCD4 | Q9BRC7 | 0 | 0 | 0 | 0 | 0 |
| PLCD4 | Q9BRC7-2 | 0 | 0 | 0 | 0 | 0 |
| PLCG1 | P19174-2 | 391284.42 | 0 | 181165.42 | 286945.16 | 146051.28 |
| PLCG2 | P16885 | 0 | 0 | 0 | 0 | 0 |
| PLCL1 | Q15111 | 0 | 0 | 2009190.4 | 0 | 0 |
| PLD2 | O14939-3 | 0 | 0 | 0 | 0 | 0 |
| PLD3 | Q8IV08 | 174351.33 | 145157.5 | 389486.84 | 138394.77 | 0 |
| PLEC | Q15149-6 | 0 | 108046.484 | 147053.67 | 150780.27 | 158605.38 |
| PLEC | Q15149-3 | 115806.945 | 245314.55 | 231981.75 | 265881.885 | 298825.136 |
| PLEC | Q15149-9 | 115806.945 | 245314.55 | 231981.75 | 265881.885 | 298825.136 |
| PLEK | P08567 | 0 | 0 | 0 | 0 | 0 |
| PLEKHA2 | Q9HB19 | 0 | 0 | 0 | 0 | 0 |
| PLEKHA5 | Q9HAU0-2 | 0 | 0 | 0 | 0 | 0 |
| PLEKHO2 | Q8TD55 | 0 | 0 | 0 | 0 | 0 |
| PLG | P00747 | 0 | 161035.48 | 235307.73 | 642754.665 | 149166.992 |
| PLGRKT | Q9HBL7 | 0 | 0 | 0 | 0 | 0 |
| PLIN1 | O60240 | 0 | 0 | 0 | 0 | 0 |
| PLIN2 | Q99541 | 0 | 0 | 78032.03 | 0 | 0 |
| PLIN3 | O60664-4 | 830691.25 | 342916.7 | 563523.44 | 556366.5 | 391664.12 |
| PLIN3 | O60664-3 | 226507.12 | 93890.836 | 0 | 34730.336 | 0 |
| PLIN4 | Q96Q06-2 | 0 | 0 | 0 | 0 | 0 |
| PLIN5 | Q00G26 | 0 | 0 | 0 | 0 | 0 |
| PLK1 | P53350 | 0 | 0 | 0 | 0 | 0 |
| PLN | P26678 | 0 | 0 | 0 | 0 | 0 |
| PLOD1 | Q02809-2 | 457041.973 | 360389.8 | 841020.99 | 690657.41 | 495865.21 |
| PLOD2 | O00469-2 | 141920.08 | 301747.72 | 400925.5 | 206418.95 | 0 |
| PLOD3 | O60568 | 317082.78 | 208045.28 | 282348.66 | 334769.7 | 190951.8 |
| PLP2 | Q04941 | 0 | 0 | 0 | 0 | 0 |
| PLPBP | O94903 | 483630.34 | 408069.2 | 371663.72 | 218569.08 | 111027.19 |
| PLPP1 | O14494-2 | 0 | 0 | 49675.043 | 37412.42 | 0 |
| PLPP3 | O14495 | 0 | 0 | 27770.76 | 0 | 0 |
| PLRG1 | O43660 | 200925.694 | 0 | 150075.88 | 0 | 0 |
| PLRG1 | O43660-2 | 0 | 0 | 0 | 0 | 0 |
| PLS3 | P13797 | 440399.97 | 237387.12 | 490824.7 | 457334.88 | 444358.34 |
| PLS3 | P13797-2 | 0 | 0 | 0 | 0 | 0 |
| PLSCR1 | O15162-2 | 0 | 0 | 0 | 0 | 0 |

| Gene | ID | s1_16 | s2_21 | s2_22 | s2_23 | s3_31 |
|---|---|---|---|---|---|---|
| PLSCR3 | Q9NRY6 | 0 | 0 | 0 | 0 | 0 |
| PLTP | P55058-2 | 0 | 0 | 0 | 170859.44 | 89054.586 |
| PLVAP | Q9BX97 | 0 | 0 | 0 | 0 | 0 |
| PLXDC2 | Q6UX71 | 0 | 0 | 106803.2 | 114832.07 | 0 |
| PLXDC2 | Q6UX71-2 | 0 | 0 | 29678.314 | 0 | 0 |
| PLXNA4 | Q9HCM2 | 0 | 0 | 0 | 0 | 0 |
| PLXNB2 | O15031 | 156361.22 | 109139.31 | 105546.2 | 162936.69 | 113448.75 |
| PLXNC1 | O60486 | 0 | 0 | 33201.25 | 0 | 49134.695 |
| PLXND1 | Q9Y4D7 | 0 | 0 | 0 | 0 | 0 |
| PM20D2 | Q8IYS1 | 0 | 0 | 0 | 0 | 0 |
| PMEL | P40967-2 | 0 | 0 | 0 | 0 | 0 |
| PMF1 | Q6P1K2-3 | 0 | 0 | 0 | 0 | 0 |
| PMF1 | Q6P1K2-4 | 0 | 0 | 0 | 0 | 0 |
| PML | P29590 | 0 | 0 | 0 | 0 | 72561.24 |
| PML | P29590-11 | 0 | 0 | 0 | 0 | 73065.03 |
| PMM2 | O15305-2 | 0 | 203036.84 | 77478.87 | 0 | 0 |
| PMPCA | Q10713 | 151228.67 | 0 | 95640.125 | 134877.55 | 93394.32 |
| PMPCB | O75439 | 256833.64 | 0 | 184450.84 | 220172.42 | 134647.16 |
| PMS1 | P54277-2 | 0 | 0 | 0 | 0 | 0 |
| PMVK | Q15126 | 180857.19 | 0 | 57672.93 | 156597.89 | 39329.99 |
| PNKD | Q8N490-2 | 0 | 0 | 0 | 0 | 0 |
| PNKP | Q96T60 | 183763.42 | 0 | 141110.47 | 0 | 0 |
| PNN | Q9H307 | 92166.44 | 219459.89 | 178310.97 | 0 | 0 |
| PNO1 | Q9NRX1 | 0 | 0 | 0 | 0 | 0 |
| PNP | P00491 | 266157.22 | 123421.57 | 227026.4 | 188249.72 | 422371.62 |
| PNPLA6 | Q8IY17-2 | 0 | 0 | 0 | 0 | 0 |
| PNPO | Q9NVS9-3 | 0 | 0 | 50238.98 | 0 | 0 |
| PNPT1 | Q8TCS8 | 115065.24 | 0 | 87154.54 | 128431.61 | 71953.3 |
| PODXL | O00592-2 | 0 | 0 | 0 | 0 | 0 |
| POF1B | Q8WVV4-1 | 0 | 0 | 0 | 0 | 0 |
| POFUT1 | Q9H488 | 167333.38 | 472525.4 | 233267.19 | 224550.17 | 187132.03 |
| POFUT1 | Q9H488-2 | 0 | 0 | 0 | 0 | 0 |
| POFUT2 | Q9Y2G5 | 0 | 254547.56 | 185365.33 | 118367.54 | 0 |
| POGLUT1 | Q8NBL1 | 0 | 0 | 0 | 0 | 0 |
| POGLUT2 | Q6UW63 | 248099.1 | 0 | 157474.81 | 281342.5 | 154048.9 |
| POGLUT3 | Q7Z4H8 | 481682.3 | 490799.97 | 554315 | 655019.94 | 399705.06 |
| POGZ | Q7Z3K3-2 | 207133.586 | 183985.663 | 160558.175 | 174632.795 | 49214.965 |
| POLA1 | P09884 | 0 | 0 | 0 | 0 | 0 |
| POLA2 | Q14181 | 0 | 0 | 0 | 0 | 0 |
| POLB | P06746 | 161396.61 | 0 | 0 | 0 | 0 |
| POLD1 | P28340 | 0 | 0 | 93512.1 | 0 | 0 |
| POLD2 | P49005 | 154671.86 | 0 | 75060.27 | 0 | 0 |
| POLD3 | Q15054 | 0 | 0 | 0 | 0 | 0 |

| Gene | ID | s1_16 | s2_21 | s2_22 | s2_23 | s3_31 |
|---|---|---|---|---|---|---|
| POLDIP2 | Q9Y2S7 | 171822.55 | 0 | 106021.82 | 141308.03 | 0 |
| POLDIP3 | Q9BY77-2 | 72092.41 | 90215.23 | 84139.586 | 72831.7 | 59936.074 |
| POLE2 | P56282-2 | 0 | 0 | 0 | 0 | 0 |
| POLE3 | Q9NRF9 | 0 | 0 | 0 | 0 | 0 |
| POLI | Q9UNA4 | 0 | 0 | 0 | 0 | 0 |
| POLR1A | O95602 | 0 | 0 | 53264.2 | 67183.266 | 0 |
| POLR1C | O15160 | 350117.97 | 0 | 156097.95 | 182449.92 | 0 |
| POLR1C | O15160-2 | 0 | 0 | 0 | 0 | 0 |
| POLR1E | Q9GZS1-1 | 0 | 0 | 0 | 0 | 0 |
| POLR1F | Q3B726 | 0 | 0 | 0 | 0 | 0 |
| POLR2A | P24928 | 56664.614 | 0 | 137808.56 | 166620.668 | 89013.35 |
| POLR2B | P30876 | 0 | 0 | 117630.445 | 53213.09 | 0 |
| POLR2C | P19387 | 364942.218 | 0 | 135361.47 | 227961.278 | 171389.84 |
| POLR2D | O15514 | 274683.84 | 0 | 73171.41 | 0 | 0 |
| POLR2E | P19388 | 0 | 60013.9 | 471046.7 | 0 | 558674.25 |
| POLR2G | P62487 | 126810.84 | 0 | 0 | 0 | 0 |
| POLR2H | P52434 | 444067.12 | 0 | 131947.5 | 268649.023 | 225088.145 |
| POLR2H | P52434-4 | 0 | 0 | 0 | 0 | 0 |
| POLR2I | P36954 | 0 | 0 | 0 | 0 | 0 |
| POLR2J | P52435 | 0 | 0 | 0 | 0 | 0 |
| POLR2K | P53803 | 0 | 0 | 0 | 0 | 0 |
| POLR2M | P0CAP2-3 | 0 | 0 | 0 | 0 | 0 |
| POLR2M | Q6EEV4-2 | 0 | 0 | 0 | 0 | 0 |
| POLR2M | P0CAP2-2 | 0 | 0 | 0 | 0 | 0 |
| POLR3A | O14802 | 0 | 0 | 0 | 0 | 0 |
| POLR3B | Q9NW08-2 | 0 | 0 | 0 | 0 | 0 |
| POLR3C | Q9BUI4 | 0 | 0 | 36304.383 | 0 | 0 |
| POLR3D | P05423 | 0 | 0 | 0 | 0 | 0 |
| POM121B | A6NF01 | 0 | 0 | 0 | 0 | 0 |
| POMGNT1 | Q8WZA1-2 | 0 | 0 | 0 | 0 | 0 |
| POMGNT2 | Q8NAT1 | 0 | 0 | 0 | 0 | 0 |
| POMK | Q9H5K3 | 0 | 0 | 0 | 0 | 0 |
| POMT1 | Q9Y6A1-2 | 0 | 0 | 0 | 0 | 0 |
| PON1 | P27169 | 0 | 0 | 0 | 0 | 63321.703 |
| PON2 | Q15165-1 | 0 | 0 | 0 | 0 | 0 |
| POR | P16435 | 142577.4 | 152502.264 | 267744.786 | 165971.564 | 106751.695 |
| POSTN | Q15063 | 466520.855 | 2765316.28 | 2988755.81 | 8306011.1 | 4106093 |
| POSTN | Q15063-3 | 96567.67 | 972673.94 | 660415.25 | 1869965.1 | 1149549.5 |
| POTEE | Q6S8J3 | 198551349.5 | 116676983.5 | 143806170.1 | 137949418.5 | 79606751.88 |
| POTEF | A5A3E0 | 34054021.1 | 171594477 | 64473515 | 39045152.37 | 9015513.334 |
| POTEI | P0CG38 | 2140505.52 | 83180219.43 | 860375.56 | 1072559.8 | 1540350.33 |
| POTEJ | P0CG39 | 2743054.4 | 63655414.59 | 12132763 | 2019105.4 | 428995.966 |
| POTEKP | Q9BYX7 | 41873447 | 131387260.8 | 46703255.5 | 33045399.8 | 4321168.5 |

| Gene | ID | s1_16 | s2_21 | s2_22 | s2_23 | s3_31 |
| --- | --- | --- | --- | --- | --- | --- |
| POU2F1 | P14859-2 | 101013.35 | 0 | 0 | 0 | 0 |
| PPA1 | Q15181 | 884399.2 | 335948.3 | 515655.62 | 513177.62 | 355286.28 |
| PPA2 | Q9H2U2-2 | 112189.63 | 302728.2 | 257082.83 | 0 | 0 |
| PPAN | Q9NQ55-2 | 0 | 0 | 0 | 0 | 0 |
| PPAT | Q06203 | 0 | 209413.83 | 180421.16 | 0 | 0 |
| PPCS | Q9HAB8-2 | 0 | 0 | 0 | 0 | 0 |
| PPDPF | Q9H3Y8-2 | 0 | 0 | 0 | 0 | 0 |
| PPDPF | Q9H3Y8 | 0 | 0 | 0 | 0 | 0 |
| PPFIA1 | Q13136-2 | 0 | 0 | 0 | 0 | 0 |
| PPFIA3 | O75145-2 | 0 | 0 | 0 | 0 | 0 |
| PPFIA4 | O75335 | 0 | 0 | 0 | 0 | 0 |
| PPFIBP1 | Q86W92-2 | 0 | 0 | 39316.6 | 61877.215 | 48653.742 |
| PPFIBP2 | Q8ND30-2 | 0 | 0 | 0 | 0 | 0 |
| PPHLN1 | Q8NEY8-2 | 0 | 0 | 0 | 0 | 0 |
| PPIA | P62937 | 7773661.36 | 5767434.33 | 12019031.04 | 6824782.02 | 2774051.156 |
| PPIAL4C | A0A0B4J2A2 | 5087582.4 | 5033469.5 | 10848598 | 2396474.2 | 0 |
| PPIB | P23284 | 721418.33 | 4425592.5 | 4900864 | 921133.1 | 0 |
| PPIC | P45877 | 0 | 1510099.1 | 1686098.8 | 0 | 0 |
| PPID | Q08752 | 360532.75 | 0 | 132023.81 | 196160.2 | 163622.8 |
| PPIE | Q9UNP9-2 | 276844.1 | 0 | 100200.016 | 140638.55 | 113935.46 |
| PPIF | P30405 | 0 | 0 | 142292.8 | 164671.3 | 0 |
| PPIF | P30405-2 | 0 | 0 | 0 | 0 | 0 |
| PPIG | Q13427-2 | 69210.56 | 0 | 253307.16 | 220708.56 | 0 |
| PPIH | O43447 | 282305.16 | 0 | 165726.69 | 213011.66 | 146316.69 |
| PPIH | O43447-2 | 0 | 0 | 0 | 0 | 0 |
| PPIL1 | Q9Y3C6 | 0 | 213414.55 | 265143.3 | 0 | 0 |
| PPIL2 | Q13356-2 | 0 | 0 | 0 | 0 | 0 |
| PPIL2 | Q13356 | 0 | 0 | 0 | 0 | 0 |
| PPIL3 | Q9H2H8 | 345146.38 | 0 | 251767.64 | 236875.88 | 0 |
| PPIL3 | Q9H2H8-2 | 0 | 0 | 0 | 0 | 0 |
| PPIL4 | Q8WUA2 | 158777.14 | 209382.83 | 141624.62 | 178929.75 | 136719.55 |
| PPIP5K2 | O43314-2 | 0 | 0 | 0 | 0 | 0 |
| PPL | O60437 | 0 | 0 | 0 | 68705.06 | 174444.126 |
| PPM1A | P35813-3 | 0 | 0 | 153864.97 | 0 | 0 |
| PPM1B | O75688-2 | 0 | 0 | 0 | 0 | 0 |
| PPM1F | P49593 | 178533.31 | 273753.94 | 166334.75 | 199595.11 | 157989.8 |
| PPM1G | O15355 | 347898.66 | 0 | 216616.5 | 0 | 0 |
| PPME1 | Q9Y570-4 | 303353.9 | 159399.73 | 297370.28 | 408467.56 | 399271.38 |
| PPME1 | Q9Y570-2 | 0 | 0 | 0 | 0 | 0 |
| PPP1CA | P62136 | 666203.25 | 321454.5 | 723823.9 | 609891.94 | 501041.88 |
| PPP1CB | P62140 | 842057.46 | 335734.3 | 756136.04 | 756963.566 | 664770.478 |
| PPP1CC | P36873-2 | 767481.838 | 322846.5 | 772282.494 | 670876.85 | 561503.076 |
| PPP1R10 | Q96QC0 | 0 | 0 | 0 | 0 | 0 |

| Gene | ID | s1_16 | s2_21 | s2_22 | s2_23 | s3_31 |
| --- | --- | --- | --- | --- | --- | --- |
| PPP1R11 | O60927 | 175986.28 | 0 | 163836.2 | 106571.805 | 0 |
| PPP1R12A | O14974 | 0 | 271619.62 | 94828.46 | 84066.44 | 155078.71 |
| PPP1R12B | O60237-6 | 0 | 0 | 0 | 0 | 0 |
| PPP1R12C | Q9BZL4-4 | 0 | 0 | 0 | 0 | 0 |
| PPP1R14A | Q96A00-2 | 0 | 0 | 0 | 0 | 0 |
| PPP1R14B | Q96C90 | 365429.3 | 23575.133 | 324781.2 | 0 | 169453.2 |
| PPP1R14C | Q8TAE6 | 0 | 0 | 0 | 0 | 0 |
| PPP1R18 | Q6NYC8 | 25069.557 | 0 | 0 | 0 | 0 |
| PPP1R2 | P41236 | 0 | 0 | 0 | 0 | 0 |
| PPP1R21 | Q6ZMI0 | 0 | 0 | 0 | 47400.008 | 0 |
| PPP1R27 | Q86WC6 | 0 | 0 | 0 | 0 | 0 |
| PPP1R3A | Q16821 | 0 | 0 | 0 | 0 | 0 |
| PPP1R7 | Q15435 | 440235.5 | 192760 | 246416.75 | 269722.53 | 205560.47 |
| PPP1R7 | Q15435-2 | 30922.396 | 0 | 0 | 0 | 0 |
| PPP1R8 | Q12972 | 577806.63 | 0 | 297791.22 | 309185.97 | 203354.42 |
| PPP1R8 | Q12972-2 | 0 | 0 | 0 | 0 | 0 |
| PPP1R9B | Q96SB3 | 0 | 0 | 119957.53 | 172827.28 | 0 |
| PPP2CA | P67775 | 721143.75 | 362628.38 | 702249.6 | 575677.4 | 609156.25 |
| PPP2CB | P62714 | 721143.75 | 363463 | 708818.94 | 575677.4 | 609156.25 |
| PPP2R1A | P30153 | 859427.483 | 515871.028 | 559112.003 | 915046.94 | 529541.32 |
| PPP2R2A | P63151 | 276462.962 | 278464.5 | 202849.55 | 315587.746 | 271453.805 |
| PPP2R2A | P63151-2 | 0 | 0 | 0 | 0 | 0 |
| PPP2R5A | Q15172 | 0 | 0 | 25766.885 | 0 | 0 |
| PPP2R5C | Q13362-4 | 0 | 0 | 299269.84 | 423622.47 | 179586.75 |
| PPP2R5D | Q14738-2 | 0 | 0 | 130043.96 | 156845.05 | 82026.12 |
| PPP2R5E | Q16537-2 | 0 | 0 | 0 | 0 | 0 |
| PPP3CA | Q08209 | 0 | 255372.38 | 215728.31 | 89711.64 | 124935.83 |
| PPP3CB | P16298-4 | 0 | 370308.66 | 319152.22 | 86648.55 | 0 |
| PPP3CB | P16298-2 | 0 | 0 | 0 | 0 | 0 |
| PPP3R1 | P63098 | 311706.7 | 0 | 168158.39 | 277677.78 | 172102.73 |
| PPP4C | P60510 | 379552.47 | 353279.34 | 189375.45 | 252051.27 | 122019.65 |
| PPP4R1 | Q8TF05-2 | 0 | 0 | 55063.87 | 0 | 0 |
| PPP4R2 | Q9NY27 | 0 | 0 | 0 | 0 | 0 |
| PPP4R3A | Q6IN85-2 | 0 | 0 | 33681.953 | 0 | 0 |
| PPP5C | P53041 | 293702.25 | 209825.2 | 321197.84 | 294185.3 | 155896.58 |
| PPP6C | O00743-3 | 0 | 84328.01 | 170397.69 | 0 | 0 |
| PPP6R1 | Q9UPN7 | 0 | 0 | 75234.44 | 0 | 0 |
| PPP6R3 | Q5H9R7-2 | 0 | 0 | 40043.543 | 0 | 51476.69 |
| PPT1 | P50897 | 517950.28 | 463458.06 | 584310.25 | 271479.25 | 210851.83 |
| PPTC7 | Q8NI37 | 0 | 0 | 0 | 0 | 0 |
| PPWD1 | Q96BP3 | 99170.27 | 0 | 52826.547 | 93582.92 | 0 |
| PQBP1 | O60828-2 | 0 | 0 | 0 | 0 | 0 |
| PRAF2 | O60831 | 0 | 42142.25 | 138306.94 | 20114.836 | 0 |

| Gene | ID | s1_16 | s2_21 | s2_22 | s2_23 | s3_31 |
| --- | --- | --- | --- | --- | --- | --- |
| PRAMEF14 | Q5SWL7 | 0 | 0 | 0 | 0 | 0 |
| PRCC | Q92733 | 0 | 0 | 0 | 0 | 0 |
| PRCP | P42785-2 | 222911.06 | 0 | 170988.6 | 177792.42 | 212856.8 |
| PRDM11 | Q9NQV5-2 | 0 | 0 | 0 | 0 | 0 |
| PRDM16 | Q9HAZ2-2 | 0 | 0 | 0 | 0 | 0 |
| PRDX1 | Q06830 | 533826.84 | 1455103.5 | 2231046.167 | 534283.56 | 102705.63 |
| PRDX2 | P32119 | 4389810.15 | 2020202.5 | 2694262.308 | 3449515.11 | 3074337.53 |
| PRDX3 | P30048 | 1531929.2 | 1121918.6 | 1197745.9 | 962963.8 | 460907.3 |
| PRDX3 | P30048-2 | 238987.988 | 71941.266 | 59397.254 | 0 | 0 |
| PRDX4 | Q13162 | 1056414.424 | 1458855.71 | 1678671.4 | 825695.905 | 190515.8 |
| PRDX5 | P30044-2 | 1231999.12 | 553046 | 496553.94 | 696649.25 | 749387.3 |
| PRDX6 | P30041 | 4823727.97 | 2180221.8 | 5591515.455 | 7562456.35 | 5623489.933 |
| PREB | Q9HCU5 | 0 | 51069.527 | 566997.418 | 45830.312 | 39018.28 |
| PRELP | P51888 | 121854.734 | 277222.14 | 328711.98 | 224209.71 | 60960.402 |
| PREP | P48147 | 724365.6 | 277426.8 | 473937.84 | 545435.1 | 431220.06 |
| PREPL | Q4J6C6-4 | 0 | 0 | 133869.45 | 294228.12 | 275034.75 |
| PREX1 | Q8TCU6-3 | 0 | 0 | 74876.85 | 0 | 0 |
| PRG2 | P13727 | 0 | 0 | 0 | 0 | 0 |
| PRH1 | P02810 | 0 | 0 | 0 | 0 | 0 |
| PRIM1 | P49642 | 0 | 0 | 0 | 0 | 0 |
| PRKAA1 | Q13131-2 | 0 | 0 | 97671.8 | 84336.77 | 0 |
| PRKAA2 | P54646 | 0 | 0 | 0 | 0 | 0 |
| PRKAB1 | Q9Y478 | 0 | 0 | 84685.49 | 0 | 0 |
| PRKAB2 | O43741 | 0 | 0 | 106568.56 | 0 | 13712.857 |
| PRKACA | P17612-2 | 226412.98 | 291238.06 | 509872.53 | 570615.56 | 949561.4 |
| PRKACB | P22694-2 | 0 | 284481.56 | 118702.445 | 197474.69 | 295430.28 |
| PRKAG1 | P54619-3 | 161342.69 | 0 | 129788.35 | 170676.22 | 139916.48 |
| PRKAG1 | P54619-2 | 0 | 0 | 0 | 0 | 0 |
| PRKAG3 | Q9UGI9-2 | 0 | 0 | 0 | 0 | 0 |
| PRKAR1A | P10644 | 1097718.81 | 446824.97 | 706770.9 | 756665.225 | 862729.65 |
| PRKAR1B | P31321 | 0 | 0 | 48856.82 | 126202.195 | 132278.66 |
| PRKAR2A | P13861-2 | 201289.57 | 357911.35 | 204552.07 | 232712.637 | 175652 |
| PRKAR2B | P31323 | 179621.87 | 280270.8 | 257223.3 | 0 | 0 |
| PRKCA | P17252 | 0 | 0 | 65976.17 | 0 | 0 |
| PRKCD | Q05655 | 0 | 0 | 0 | 0 | 0 |
| PRKCE | Q02156 | 0 | 0 | 0 | 0 | 0 |
| PRKCI | P41743 | 0 | 0 | 0 | 0 | 0 |
| PRKCQ | Q04759-2 | 0 | 0 | 0 | 0 | 0 |
| PRKCSH | P14314-2 | 1308147.117 | 977536.9 | 1453205 | 429120.34 | 237359.67 |
| PRKD2 | Q9BZL6-2 | 0 | 0 | 0 | 0 | 0 |
| PRKDC | P78527 | 824357.967 | 794028.15 | 810567.29 | 672358.56 | 521293.142 |
| PRKG1 | Q13976 | 0 | 0 | 109434.055 | 134710.2 | 117286.47 |
| PRKRA | O75569-2 | 146344.92 | 0 | 91295.29 | 116100.164 | 0 |

| Gene | ID | s1_16 | s2_21 | s2_22 | s2_23 | s3_31 |
|---|---|---|---|---|---|---|
| PRMT1 | Q99873-3 | 771906.95 | 234766.313 | 380922 | 472016.114 | 360547.366 |
| PRMT5 | O14744-5 | 206085.8 | 221025.69 | 213522.94 | 205188.3 | 182241.36 |
| PRMT5 | O14744-2 | 0 | 0 | 0 | 0 | 0 |
| PRMT6 | Q96LA8 | 0 | 0 | 0 | 0 | 0 |
| PRNP | P04156 | 0 | 0 | 0 | 0 | 0 |
| PROB1 | E7EW31 | 0 | 0 | 0 | 77139.555 | 82014.695 |
| PROC | P04070-2 | 0 | 0 | 0 | 0 | 0 |
| PROCR | Q9UNN8 | 0 | 0 | 59969.734 | 167909.58 | 0 |
| PROM1 | O43490-2 | 0 | 0 | 0 | 0 | 0 |
| PROS1 | P07225 | 0 | 0 | 0 | 0 | 0 |
| PRPF18 | Q99633 | 0 | 0 | 0 | 0 | 0 |
| PRPF19 | Q9UMS4 | 1477301 | 434900.75 | 798105.68 | 1141494.13 | 600323.71 |
| PRPF3 | O43395 | 203762.413 | 0 | 186334.44 | 149284.33 | 0 |
| PRPF31 | Q8WWY3 | 382230.475 | 117435.57 | 248561.03 | 381430.98 | 247306.19 |
| PRPF38A | Q8NAV1 | 0 | 0 | 0 | 0 | 0 |
| PRPF38B | Q5VTL8-2 | 0 | 0 | 0 | 0 | 0 |
| PRPF39 | Q86UA1 | 0 | 0 | 0 | 0 | 0 |
| PRPF4 | O43172-2 | 197492.17 | 74677.39 | 113414.26 | 128078.766 | 0 |
| PRPF40A | O75400-2 | 51370.855 | 0 | 228464.81 | 151957.33 | 0 |
| PRPF40A | O75400 | 104381.83 | 102864.83 | 94047.086 | 106209.414 | 92888.88 |
| PRPF4B | Q13523 | 79446.54 | 168867.5 | 133586.31 | 130714.69 | 25418.566 |
| PRPF6 | O94906-2 | 200270.7 | 248253.17 | 206512.55 | 64491.586 | 0 |
| PRPF8 | Q6P2Q9 | 524844.536 | 328337.395 | 364444.347 | 417093.345 | 365203.386 |
| PRPH | P41219-2 | 3159557.14 | 3317543.78 | 3013964.82 | 4813875.48 | 3456294.55 |
| PRPS1 | P60891 | 260621.88 | 233669.69 | 239558.19 | 149808.81 | 49797.867 |
| PRPS2 | P11908-2 | 338123.28 | 241240.39 | 203532.84 | 140766.94 | 39480.785 |
| PRPSAP1 | Q14558-2 | 0 | 0 | 120339.266 | 82159.414 | 0 |
| PRPSAP2 | O60256-2 | 220899.6 | 0 | 192861.73 | 184696.8 | 139666.81 |
| PRR12 | Q9ULL5 | 0 | 0 | 0 | 0 | 0 |
| PRR12 | Q9ULL5-2 | 0 | 0 | 0 | 0 | 0 |
| PRR25 | Q96S07 | 0 | 0 | 0 | 0 | 0 |
| PRR32 | B1ATL7 | 0 | 0 | 0 | 0 | 0 |
| PRR33 | A8MZF0 | 0 | 0 | 0 | 0 | 0 |
| PRR4 | Q16378 | 0 | 0 | 0 | 0 | 0 |
| PRRC1 | Q96M27-2 | 142622.75 | 290434.47 | 158483.35 | 179066.81 | 92189.359 |
| PRRC2A | P48634-2 | 0 | 0 | 0 | 0 | 0 |
| PRRC2B | Q5JSZ5-5 | 27786.715 | 0 | 0 | 0 | 0 |
| PRRC2C | Q9Y520-3 | 184875.94 | 37573.613 | 44235.97 | 32733.676 | 41236.773 |
| PRRC2C | Q9Y520-2 | 0 | 0 | 0 | 0 | 0 |
| PRRX1 | P54821-2 | 0 | 300397.34 | 243969.44 | 0 | 0 |
| PRRX2 | Q99811 | 0 | 0 | 0 | 0 | 0 |
| PRSS1 | P07477 | 0 | 0 | 0 | 0 | 0 |
| PRSS3 | P35030-2 | 0 | 0 | 0 | 0 | 0 |

| Gene | ID | s1_16 | s2_21 | s2_22 | s2_23 | s3_31 |
|---|---|---|---|---|---|---|
| PRTFDC1 | Q9NRG1 | 0 | 0 | 146288.53 | 0 | 0 |
| PRTG | Q2VWP7 | 0 | 0 | 0 | 0 | 0 |
| PRTN3 | P24158 | 0 | 0 | 0 | 0 | 0 |
| PRUNE1 | Q86TP1-2 | 0 | 0 | 59518.58 | 0 | 42173.16 |
| PRX | Q9BXM0-3 | 0 | 0 | 0 | 0 | 0 |
| PRXL2A | Q9BRX8-2 | 347638.38 | 199961.07 | 431373.993 | 313107.9 | 459527.812 |
| PRXL2B | Q8TBF2-2 | 0 | 0 | 39853.88 | 0 | 72889.805 |
| PSAP | P07602-2 | 0 | 0 | 0 | 0 | 0 |
| PSAT1 | Q9Y617 | 340999.12 | 638725.9 | 380133.53 | 298399.6 | 200498.39 |
| PSAT1 | Q9Y617-2 | 0 | 0 | 0 | 0 | 0 |
| PSEN1 | P49768-2 | 0 | 0 | 0 | 0 | 0 |
| PSIP1 | O75475 | 3501698 | 324665.7 | 1091833 | 1402855.073 | 694429.06 |
| PSMA1 | P25786-2 | 724394.228 | 692213.9 | 264192.5 | 229053.36 | 353071.1 |
| PSMA2 | P25787 | 1529349.343 | 280016.444 | 1025753.94 | 1012719.055 | 1128041.126 |
| PSMA3 | P25788-2 | 1261202.9 | 710910.8 | 1151429.1 | 290140.2 | 0 |
| PSMA4 | P25789 | 580411.723 | 219357.94 | 545544.44 | 470793.585 | 341578.392 |
| PSMA5 | P28066 | 1540695.945 | 488729.53 | 1462617.9 | 731889.1 | 740727.068 |
| PSMA6 | P60900 | 1067802.565 | 370073.16 | 1611469 | 850857.56 | 955886.25 |
| PSMA6 | P60900-2 | 0 | 0 | 0 | 0 | 0 |
| PSMA7 | O14818 | 1091687.66 | 824699.2 | 734301.448 | 633995.738 | 342025.47 |
| PSMB1 | P20618 | 497076.44 | 370763.676 | 297279.16 | 295231.56 | 168906.56 |
| PSMB10 | P40306 | 0 | 0 | 0 | 0 | 0 |
| PSMB2 | P49721 | 656230.7 | 353750.2 | 714673.44 | 535223.18 | 743348.97 |
| PSMB3 | P49720 | 1637879.443 | 352815.682 | 1484586.555 | 1157422.427 | 1060461.848 |
| PSMB4 | P28070 | 842047.065 | 284933.75 | 499747.6 | 678211.456 | 413131.7 |
| PSMB5 | P28074 | 828474.01 | 221961.71 | 495875.03 | 564936.345 | 673517.294 |
| PSMB5 | P28074-3 | 43912.91 | 0 | 0 | 0 | 0 |
| PSMB6 | P28072 | 388395.12 | 1332281.5 | 276435.84 | 277592.9 | 260828.48 |
| PSMB7 | Q99436 | 666135.013 | 386931.62 | 234240.11 | 434652.88 | 483609.62 |
| PSMB8 | P28062 | 0 | 0 | 0 | 0 | 0 |
| PSMC1 | P62191 | 720100.451 | 129967.63 | 549275.94 | 657057.1 | 519046.72 |
| PSMC2 | P35998 | 765514.685 | 153307.8 | 365416.1 | 711708.474 | 593265.126 |
| PSMC3 | P17980 | 856479.877 | 265089.97 | 661071.836 | 528524.92 | 540762.14 |
| PSMC4 | P43686 | 537951.606 | 457883.67 | 304437.16 | 445205.926 | 336634.94 |
| PSMC4 | P43686-2 | 38195.66 | 0 | 0 | 0 | 0 |
| PSMC5 | P62195 | 462233.3 | 132729.27 | 278592.62 | 333795.22 | 260113.03 |
| PSMC5 | P62195-2 | 78049.325 | 50311.24 | 0 | 48232.133 | 48282.406 |
| PSMC6 | P62333 | 829123.591 | 326736.08 | 522578.263 | 488429.94 | 343781.4 |
| PSMD1 | Q99460-2 | 440794.7 | 239876.45 | 452277.2 | 399162.03 | 258941.61 |
| PSMD10 | O75832 | 407265.1 | 266562.03 | 241577.69 | 258133.14 | 106440.414 |
| PSMD11 | O00231 | 277403.12 | 343558.8 | 312543.97 | 278056.9 | 174854.06 |
| PSMD11 | O00231-2 | 45413.59 | 88549.59 | 0 | 38854.945 | 0 |
| PSMD12 | O00232 | 430276.34 | 200704.78 | 193067.14 | 420711.367 | 334652.56 |

| Gene | ID | s1_16 | s2_21 | s2_22 | s2_23 | s3_31 |
|---|---|---|---|---|---|---|
| PSMD12 | O00232-2 | 0 | 0 | 0 | 0 | 0 |
| PSMD13 | Q9UNM6 | 227463.52 | 313827.84 | 290280.1 | 216475.28 | 89696.87 |
| PSMD14 | O00487 | 611302.25 | 569637.9 | 454131.34 | 529639.7 | 599879.25 |
| PSMD2 | Q13200 | 458839.62 | 243921.45 | 527947.038 | 593876.06 | 382573 |
| PSMD3 | O43242 | 259132.27 | 239058.95 | 469230.1 | 292712.6 | 168928.25 |
| PSMD4 | P55036 | 1089430.45 | 529220.7 | 829978.75 | 603320.6 | 319213.84 |
| PSMD5 | Q16401 | 438085.94 | 349530.28 | 739292.1 | 482722.94 | 409793.3 |
| PSMD5 | Q16401-2 | 0 | 0 | 0 | 0 | 0 |
| PSMD6 | Q15008 | 155594.4 | 175510.97 | 202174.48 | 152724.03 | 92351.57 |
| PSMD6 | Q15008-4 | 0 | 0 | 0 | 0 | 0 |
| PSMD7 | P51665 | 270884.6 | 615308.1 | 277437.06 | 432920.9 | 325989.56 |
| PSMD8 | P48556 | 811850.44 | 0 | 300966.03 | 245327.19 | 0 |
| PSMD9 | O00233 | 0 | 261696.28 | 227794.2 | 0 | 0 |
| PSME1 | Q06323 | 516676.78 | 515508.38 | 332871.28 | 403760.7 | 287167.66 |
| PSME2 | Q9UL46 | 354934.47 | 702050.94 | 241437.52 | 330647.6 | 274978.84 |
| PSME3 | P61289-2 | 542226.94 | 0 | 267702.66 | 183198.27 | 102146.12 |
| PSME3IP1 | Q9GZU8 | 0 | 0 | 0 | 0 | 0 |
| PSMF1 | Q92530 | 171277.634 | 0 | 69801.58 | 220342.03 | 212048.03 |
| PSMG1 | O95456-2 | 164312.78 | 113846.67 | 197053.69 | 0 | 0 |
| PSMG3 | Q9BT73 | 0 | 0 | 0 | 0 | 0 |
| PSMG4 | Q5JS54-2 | 0 | 0 | 0 | 0 | 0 |
| PSPC1 | Q8WXF1 | 550059.24 | 442522.54 | 488329.98 | 288599.486 | 212149.02 |
| PSPC1 | Q8WXF1-2 | 70538.05 | 0 | 0 | 0 | 0 |
| PSPH | P78330 | 0 | 0 | 66807.14 | 0 | 0 |
| PSRC1 | Q6PGN9-2 | 0 | 0 | 0 | 0 | 0 |
| PTBP1 | P26599-2 | 6057487 | 1008321.07 | 4593919.764 | 4287110.55 | 3831242.104 |
| PTBP2 | Q9UKA9-2 | 356220.53 | 0 | 85892.3 | 0 | 0 |
| PTBP3 | O95758-1 | 86525.47 | 414251.7 | 346252.88 | 0 | 0 |
| PTCD3 | Q96EY7 | 0 | 0 | 0 | 0 | 0 |
| PTDSS1 | P48651 | 0 | 0 | 41632.715 | 0 | 0 |
| PTDSS2 | Q9BVG9 | 0 | 0 | 0 | 0 | 0 |
| PTER | Q96BW5-2 | 0 | 0 | 0 | 0 | 0 |
| PTGDS | P41222 | 0 | 0 | 0 | 0 | 0 |
| PTGES2 | Q9H7Z7 | 181232.38 | 0 | 155053.97 | 196580.83 | 220723.42 |
| PTGES3 | Q15185-4 | 477589.31 | 1302271.4 | 1510508.6 | 396561.62 | 0 |
| PTGES3 | Q15185-2 | 0 | 0 | 0 | 0 | 0 |
| PTGFRN | Q9P2B2 | 97610.27 | 767348.1 | 359608.544 | 149502.549 | 0 |
| PTGIS | Q16647 | 249429.72 | 377776.9 | 385969.13 | 379856.63 | 220773.938 |
| PTGR1 | Q14914 | 545261.3 | 616175.6 | 282903.5 | 417864.3 | 316213.4 |
| PTGR2 | Q8N8N7 | 0 | 0 | 54479.62 | 0 | 0 |
| PTK2 | Q05397-5 | 0 | 0 | 124636.18 | 158626.78 | 0 |
| PTK2 | Q05397-2 | 0 | 0 | 0 | 0 | 0 |
| PTK7 | Q13308-6 | 367211.34 | 365260.47 | 260975.06 | 257703.9 | 153681.4 |

| Gene | ID | s1_16 | s2_21 | s2_22 | s2_23 | s3_31 |
| --- | --- | --- | --- | --- | --- | --- |
| PTK7 | Q13308-4 | 0 | 35050.137 | 39502.754 | 34382.02 | 0 |
| PTMA | P06454-2 | 8496908.7 | 5686309 | 4355143.5 | 0 | 0 |
| PTMS | P20962 | 0 | 0 | 0 | 0 | 0 |
| PTN | P21246 | 0 | 0 | 0 | 0 | 0 |
| PTP4A2 | Q12974-3 | 0 | 0 | 0 | 0 | 0 |
| PTPA | Q15257-2 | 0 | 88156.086 | 154638.86 | 138945.67 | 0 |
| PTPN1 | P18031 | 0 | 0 | 0 | 0 | 0 |
| PTPN11 | Q06124-1 | 63652.707 | 94065.55 | 140119.88 | 152545.5 | 178982.12 |
| PTPN12 | Q05209 | 0 | 0 | 0 | 0 | 0 |
| PTPN12 | Q05209-2 | 0 | 0 | 0 | 22500.195 | 38933.68 |
| PTPN21 | Q16825 | 0 | 0 | 0 | 0 | 0 |
| PTPN23 | Q9H3S7 | 0 | 75489.01 | 0 | 49547.316 | 39196.434 |
| PTPN6 | P29350-2 | 0 | 0 | 0 | 0 | 0 |
| PTPN6 | P29350-3 | 0 | 0 | 0 | 0 | 0 |
| PTPN9 | P43378 | 0 | 0 | 0 | 0 | 0 |
| PTPRA | P18433-6 | 0 | 0 | 63028.46 | 0 | 0 |
| PTPRD | P23468-2 | 0 | 89195.66 | 119990.312 | 122272.06 | 89229.664 |
| PTPRF | P10586-2 | 0 | 0 | 0 | 137364.05 | 75064.52 |
| PTPRS | Q13332-2 | 0 | 108521.29 | 102743.984 | 97574.67 | 80660.305 |
| PTRH2 | Q9Y3E5 | 0 | 0 | 0 | 54270.95 | 40338.656 |
| PTRHD1 | Q6GMV3 | 0 | 0 | 31613.564 | 84230.6 | 111268.69 |
| PTX3 | P26022 | 348190.37 | 249542.786 | 367759.88 | 249736.049 | 95933.03 |
| PUDP | Q08623 | 194392.8 | 0 | 54394.84 | 129413.97 | 99538.13 |
| PUDP | Q08623-2 | 0 | 0 | 0 | 0 | 0 |
| PUF60 | Q9UHX1-2 | 1131521.57 | 751696.6 | 939426.1 | 746335.575 | 521730.9 |
| PUF60 | Q9UHX1-6 | 1039194.05 | 751696.6 | 999632.94 | 739581.625 | 499844.5 |
| PUM1 | Q14671-2 | 0 | 0 | 0 | 0 | 0 |
| PUM1 | Q14671-4 | 0 | 0 | 0 | 0 | 0 |
| PUM2 | Q8TB72-2 | 0 | 0 | 0 | 0 | 0 |
| PUM3 | Q15397 | 0 | 0 | 69993.21 | 0 | 0 |
| PURA | Q00577 | 102712.27 | 0 | 148070.78 | 148736.97 | 136778.66 |
| PURB | Q96QR8 | 358777.831 | 426749.38 | 336436.7 | 428702.16 | 364460.1 |
| PUS7 | Q96PZ0-2 | 0 | 0 | 0 | 0 | 0 |
| PVALB | P20472 | 0 | 0 | 0 | 0 | 0 |
| PWP1 | Q13610 | 0 | 0 | 120356.27 | 0 | 0 |
| PWP2 | Q15269 | 0 | 0 | 345945.72 | 0 | 195888.9 |
| PWWP3A | Q2TAK8-3 | 0 | 0 | 0 | 0 | 0 |
| PXDN | Q92626 | 238719.364 | 595126.502 | 262570.033 | 348514.347 | 197673.121 |
| PXN | P49023-2 | 14478.084 | 0 | 0 | 38192.125 | 48865.65 |
| PYCARD | Q9ULZ3-2 | 0 | 0 | 0 | 0 | 0 |
| PYCR1 | P32322 | 131342.64 | 341698.44 | 254625.02 | 165611.97 | 57055.184 |
| PYCR1 | P32322-2 | 49230.715 | 89189.695 | 0 | 46852.746 | 0 |
| PYCR1 | P32322-3 | 49230.715 | 89189.695 | 0 | 46852.746 | 0 |

| Gene | ID | s1_16 | s2_21 | s2_22 | s2_23 | s3_31 |
|---|---|---|---|---|---|---|
| PYCR2 | Q96C36 | 113616.77 | 418707.8 | 197381.56 | 121977.74 | 0 |
| PYCR3 | Q53H96-2 | 0 | 0 | 0 | 0 | 0 |
| PYGB | P11216 | 268458.744 | 568265.44 | 551804.94 | 638026.3 | 454517.78 |
| PYGL | P06737-2 | 59147.402 | 325678.25 | 360504.34 | 417315.675 | 300720 |
| PYGM | P11217 | 223943.83 | 722094.9 | 457747.06 | 459698.78 | 646786.58 |
| PYGO2 | Q9BRQ0 | 0 | 0 | 0 | 0 | 0 |
| PYM1 | Q9BRP8-2 | 0 | 0 | 0 | 0 | 0 |
| PZP | P20742 | 0 | 0 | 106130.18 | 483063.88 | 222787.77 |
| QARS1 | P47897 | 83245.78 | 232728.3 | 105195.73 | 162525.56 | 86849.22 |
| QARS1 | P47897-2 | 0 | 0 | 0 | 0 | 0 |
| QDPR | P09417 | 236542.12 | 311031.75 | 237360.05 | 163773.64 | 0 |
| QKI | Q96PU8-6 | 296773.71 | 219601.055 | 250749.475 | 204047.22 | 171187.19 |
| QKI | Q96PU8-3 | 0 | 0 | 0 | 0 | 0 |
| QPRT | Q15274 | 0 | 443465.97 | 348024.6 | 0 | 0 |
| QRICH1 | Q2TAL8 | 49809.285 | 0 | 0 | 0 | 0 |
| QRSL1 | Q9H0R6-2 | 0 | 0 | 0 | 0 | 0 |
| QSER1 | Q2KHR3-2 | 0 | 0 | 0 | 0 | 0 |
| QSOX1 | O00391-2 | 0 | 0 | 0 | 0 | 0 |
| QSOX2 | Q6ZRP7 | 0 | 24715.062 | 30722.918 | 23356.078 | 0 |
| QTRT1 | Q9BXR0-2 | 0 | 0 | 0 | 0 | 0 |
| QTRT2 | Q9H974-2 | 0 | 0 | 0 | 0 | 0 |
| RAB10 | P61026 | 0 | 699707.9 | 677062.1 | 544722.1 | 632305.44 |
| RAB11A | P62491 | 490295.53 | 708089.4 | 801049 | 416463.97 | 182983.9 |
| RAB11B | Q15907 | 1091312.8 | 607534.9 | 1191110.5 | 992582.25 | 610913.56 |
| RAB11B | Q15907-2 | 0 | 0 | 0 | 0 | 0 |
| RAB11FIP5 | Q9BXF6 | 0 | 0 | 0 | 0 | 0 |
| RAB12 | Q6IQ22 | 0 | 0 | 0 | 0 | 0 |
| RAB13 | P51153 | 0 | 0 | 877841.5 | 663984.2 | 0 |
| RAB14 | P61106 | 336961 | 539673.4 | 531281 | 233799.45 | 96555.914 |
| RAB18 | Q9NP72 | 0 | 200305.36 | 144024.86 | 227654.92 | 0 |
| RAB18 | Q9NP72-2 | 0 | 0 | 0 | 0 | 0 |
| RAB1A | P62820 | 1823802.905 | 814698.44 | 2144124.124 | 1792833.1 | 1446855.6 |
| RAB1B | Q9H0U4 | 1509450.68 | 727780.436 | 1640311.013 | 1408035.6 | 1240477.8 |
| RAB1C | Q92928 | 2035412.5 | 1259539.2 | 2894216 | 1110898.9 | 1081623 |
| RAB21 | Q9UL25 | 0 | 117272.6 | 214596.25 | 320092.25 | 0 |
| RAB22A | Q9UL26 | 0 | 0 | 0 | 0 | 0 |
| RAB23 | Q9ULC3 | 0 | 0 | 93061.2 | 0 | 0 |
| RAB24 | Q969Q5 | 0 | 0 | 0 | 0 | 0 |
| RAB2A | P61019 | 450097.8 | 1161594.2 | 881274.44 | 531574.6 | 204043.9 |
| RAB2B | Q8WUD1 | 444296.03 | 922609.9 | 726992.56 | 565712.44 | 311772.6 |
| RAB31 | Q13636 | 0 | 0 | 0 | 0 | 0 |
| RAB32 | Q13637 | 0 | 0 | 33639.008 | 99516.63 | 0 |
| RAB34 | Q9BZG1 | 268402.8 | 1067364.8 | 239847.648 | 137831.9 | 0 |

| Gene | ID | s1_16 | s2_21 | s2_22 | s2_23 | s3_31 |
|---|---|---|---|---|---|---|
| RAB34 | P0DI83 | 0 | 0 | 0 | 0 | 0 |
| RAB35 | Q15286 | 1274674.4 | 2083491.4 | 938617.5 | 615812.56 | 1025409.4 |
| RAB3A | P20336 | 0 | 0 | 473972.06 | 188542.67 | 0 |
| RAB3B | P20337 | 0 | 0 | 0 | 0 | 0 |
| RAB3D | O95716 | 0 | 0 | 327088.9 | 201666.03 | 0 |
| RAB3GAP1 | Q15042-4 | 0 | 0 | 69700.33 | 64204.957 | 44847.8 |
| RAB3GAP2 | Q9H2M9 | 0 | 0 | 44195.742 | 84928.43 | 62492.324 |
| RAB3IL1 | Q8TBN0-2 | 0 | 0 | 0 | 0 | 0 |
| RAB43 | Q86YS6 | 0 | 0 | 0 | 0 | 0 |
| RAB4A | P20338 | 0 | 1924854.5 | 836002.1 | 0 | 0 |
| RAB5A | P20339 | 291714 | 338765.5 | 287699.38 | 285810.72 | 294900.28 |
| RAB5A | P20339-2 | 0 | 0 | 0 | 0 | 0 |
| RAB5B | P61020 | 281849.62 | 290031.44 | 274911 | 298761.12 | 219301.84 |
| RAB5B | P61020-2 | 0 | 0 | 0 | 0 | 0 |
| RAB5C | P51148-2 | 462813.84 | 181574.88 | 632655.008 | 543575.94 | 479879.03 |
| RAB6A | P20340 | 0 | 518515.47 | 368650.38 | 142839.16 | 180111.39 |
| RAB6A | P20340-2 | 411113.28 | 180231.52 | 487885.62 | 292399.56 | 440574.88 |
| RAB7A | P51149 | 551250.56 | 466929.03 | 808549.1 | 414943.8 | 224792.73 |
| RAB8A | P61006 | 595266.3 | 629251 | 665732.7 | 268858.34 | 262727.47 |
| RAB8B | Q92930 | 0 | 2328256.5 | 904830.7 | 342720.97 | 365480.38 |
| RAB9A | P51151 | 110833.38 | 0 | 96880.85 | 130588.766 | 157780.58 |
| RAB9B | Q9NP90 | 0 | 0 | 158981.39 | 0 | 0 |
| RABEP1 | Q15276-2 | 187534.27 | 0 | 75514.42 | 23221.195 | 55428.7 |
| RABEP2 | Q9H5N1-2 | 0 | 0 | 0 | 0 | 0 |
| RABGAP1 | Q9Y3P9 | 0 | 0 | 0 | 0 | 0 |
| RABGAP1 | Q9Y3P9-3 | 0 | 0 | 0 | 0 | 0 |
| RABGAP1L | Q5R372-2 | 0 | 0 | 0 | 0 | 0 |
| RABGGTA | Q92696 | 0 | 0 | 0 | 0 | 0 |
| RABIF | P47224 | 0 | 0 | 0 | 0 | 0 |
| RABL2A | Q9UBK7-2 | 0 | 0 | 51388.11 | 0 | 0 |
| RABL3 | Q5HYI8 | 115225.02 | 0 | 0 | 0 | 49666.668 |
| RABL6 | Q3YEC7-2 | 0 | 0 | 0 | 0 | 0 |
| RABL6 | Q3YEC7 | 0 | 0 | 0 | 0 | 0 |
| RAC1 | P63000-2 | 0 | 1665749.1 | 1155986.8 | 191383.08 | 0 |
| RACK1 | P63244 | 1390819.763 | 1092379.697 | 1132019.1 | 1467720.3 | 922940.04 |
| RAD1 | O60671-2 | 0 | 0 | 0 | 0 | 0 |
| RAD21 | O60216 | 287038.008 | 151766.75 | 119757.69 | 219465.03 | 168127.78 |
| RAD23A | P54725 | 227955.12 | 599632.94 | 269152.3 | 275146.62 | 340278.53 |
| RAD23A | P54725-3 | 228110.48 | 547176.7 | 162771.33 | 264472.6 | 325867.44 |
| RAD23A | P54725-2 | 0 | 0 | 0 | 0 | 0 |
| RAD23B | P54727 | 1363190.787 | 268650.56 | 707494.8 | 1016203.06 | 1035607.9 |
| RAD23B | P54727-2 | 0 | 0 | 0 | 0 | 0 |
| RAD50 | Q92878-2 | 187199.4 | 0 | 71978.055 | 144143.62 | 108976.13 |

| Gene | ID | s1_16 | s2_21 | s2_22 | s2_23 | s3_31 |
|---|---|---|---|---|---|---|
| RAE1 | P78406 | 348260.61 | 112677.64 | 216239.415 | 76364.26 | 55989.96 |
| RAF1 | P04049-2 | 0 | 0 | 0 | 0 | 33262.215 |
| RAI1 | Q7Z5J4-2 | 0 | 0 | 0 | 0 | 0 |
| RAI14 | Q9P0K7-2 | 145050.262 | 176067.68 | 100662.97 | 166969.23 | 68565.92 |
| RALA | P11233 | 0 | 0 | 51461.62 | 93838.414 | 192140.97 |
| RALB | P11234-2 | 0 | 0 | 46610.414 | 98593.34 | 187438.39 |
| RALGAPA1 | Q6GYQ0-2 | 0 | 0 | 0 | 0 | 0 |
| RALGAPB | Q86X10-2 | 0 | 0 | 0 | 0 | 0 |
| RALGAPB | Q86X10-3 | 0 | 0 | 0 | 0 | 0 |
| RALY | Q9UKM9 | 776681.9 | 1133531 | 781500.3 | 382209.08 | 140597.563 |
| RAN | P62826 | 5771845.7 | 666710.88 | 2144484.01 | 1593267.784 | 1292637.19 |
| RANBP1 | P43487-2 | 0 | 410526.4 | 295316.06 | 165338.19 | 0 |
| RANBP2 | P49792 | 187194.317 | 144557.828 | 214463.854 | 155496.18 | 151205.539 |
| RANBP3 | Q9H6Z4-2 | 236874.305 | 118913.1 | 230018.79 | 88468.016 | 0 |
| RANBP6 | O60518 | 0 | 236994.72 | 538802.8 | 298001.38 | 0 |
| RANBP9 | Q96S59-2 | 0 | 0 | 0 | 0 | 0 |
| RANGAP1 | P46060 | 131905.17 | 149808.3 | 99605.29 | 92937.91 | 118982.59 |
| RAP1A | P62834 | 648176.9 | 186288.69 | 559443.7 | 634788.2 | 809973.25 |
| RAP1B | P61224 | 648176.9 | 193922.2 | 530746.1 | 606063.8 | 838730.94 |
| RAP1B | P61224-2 | 0 | 0 | 0 | 0 | 0 |
| RAP1GDS1 | P52306-5 | 0 | 0 | 85783.414 | 177668.6 | 100384.875 |
| RAP2A | P10114 | 0 | 0 | 0 | 0 | 0 |
| RAP2B | P61225 | 159475.77 | 0 | 105556.41 | 183229.42 | 160924.52 |
| RAP2C | Q9Y3L5 | 156634.33 | 0 | 108211.72 | 161660.08 | 146039.34 |
| RAPH1 | Q70E73 | 0 | 0 | 0 | 0 | 0 |
| RARG | P13631-2 | 0 | 0 | 0 | 0 | 0 |
| RARS1 | P54136 | 357140.3 | 267583.47 | 443799.58 | 447305.345 | 261769.5 |
| RARS1 | P54136-2 | 0 | 0 | 0 | 0 | 0 |
| RASA1 | P20936 | 0 | 0 | 0 | 0 | 0 |
| RASA1 | P20936-2 | 0 | 0 | 0 | 0 | 0 |
| RASA2 | Q15283-2 | 0 | 0 | 0 | 0 | 0 |
| RASA4B | C9J798 | 0 | 0 | 0 | 0 | 0 |
| RASSF4 | Q9H2L5-4 | 0 | 0 | 0 | 0 | 0 |
| RAVER1 | Q8IY67-2 | 221012.435 | 50886.41 | 97547.71 | 188670.71 | 127267.575 |
| RAVER2 | Q9HCJ3-2 | 0 | 0 | 0 | 0 | 0 |
| RAX2 | Q96IS3 | 0 | 0 | 0 | 0 | 0 |
| RBBP4 | Q09028-3 | 814968.716 | 1686255 | 538467.4 | 314637.53 | 0 |
| RBBP5 | Q15291 | 0 | 0 | 52814.46 | 0 | 0 |
| RBBP5 | Q15291-2 | 0 | 0 | 0 | 0 | 0 |
| RBBP6 | Q7Z6E9-2 | 0 | 0 | 0 | 0 | 0 |
| RBBP7 | Q16576 | 274697.28 | 506060.03 | 417384.88 | 194427.05 | 0 |
| RBBP7 | Q16576-2 | 0 | 0 | 0 | 0 | 0 |
| RBBP9 | O75884 | 0 | 0 | 0 | 0 | 0 |

| Gene | ID | s1_16 | s2_21 | s2_22 | s2_23 | s3_31 |
|---|---|---|---|---|---|---|
| RBFOX2 | O43251-6 | 396877.29 | 325458.97 | 934251.2 | 591967.75 | 189214.3 |
| RBKS | Q9H477 | 0 | 0 | 0 | 0 | 0 |
| RBM10 | P98175-2 | 233652.24 | 0 | 82957.25 | 85602.58 | 47794.5 |
| RBM12 | Q9NTZ6 | 57875.57 | 77884.734 | 58382.656 | 51113.855 | 53589.242 |
| RBM12B | Q8IXT5 | 83640.993 | 0 | 107723.53 | 57859.273 | 52187.508 |
| RBM14 | Q96PK6 | 535630.97 | 555001.59 | 318731.34 | 213918.156 | 222233.29 |
| RBM14 | Q96PK6-5 | 351794.38 | 122020.39 | 99722.1 | 65018.73 | 65570.22 |
| RBM15 | Q96T37-2 | 46518.73 | 0 | 72323.09 | 116811.36 | 79276.234 |
| RBM15B | Q8NDT2 | 45319.883 | 0 | 30644.291 | 0 | 0 |
| RBM17 | Q96I25 | 172499.89 | 0 | 73531.72 | 53968.523 | 0 |
| RBM19 | Q9Y4C8 | 0 | 0 | 0 | 0 | 0 |
| RBM22 | Q9NW64 | 244279.79 | 0 | 210346.12 | 367048.36 | 147598.83 |
| RBM22 | Q9NW64-2 | 0 | 0 | 0 | 0 | 0 |
| RBM25 | P49756 | 96526.016 | 145056.33 | 134740.97 | 127052.83 | 0 |
| RBM25 | P49756-2 | 0 | 0 | 0 | 0 | 0 |
| RBM26 | Q5T8P6 | 0 | 0 | 0 | 0 | 0 |
| RBM26 | Q5T8P6-2 | 43237.895 | 0 | 0 | 0 | 0 |
| RBM26 | Q5T8P6-3 | 43237.895 | 0 | 0 | 0 | 0 |
| RBM27 | Q9P2N5 | 0 | 0 | 0 | 0 | 0 |
| RBM28 | Q9NW13-2 | 0 | 0 | 0 | 0 | 0 |
| RBM28 | Q9NW13 | 0 | 0 | 0 | 0 | 0 |
| RBM3 | P98179 | 1060245.29 | 649401.1 | 718794.4 | 592870.1 | 374466.66 |
| RBM33 | Q96EV2 | 0 | 0 | 0 | 0 | 0 |
| RBM34 | P42696 | 0 | 0 | 39724.61 | 0 | 0 |
| RBM39 | Q14498-2 | 270519.553 | 689680.53 | 311541.2 | 370505.62 | 251096.56 |
| RBM4 | Q9BWF3 | 345831.55 | 435104.42 | 236028 | 217010.58 | 225625.3 |
| RBM42 | Q9BTD8-2 | 111930.82 | 73952.9 | 58539.62 | 83659.49 | 73058.9 |
| RBM45 | Q8IUH3-3 | 0 | 0 | 0 | 0 | 0 |
| RBM4B | Q9BQ04 | 65690.86 | 285530.7 | 236116.8 | 33451.65 | 43667.637 |
| RBM5 | P52756 | 0 | 0 | 0 | 0 | 0 |
| RBM6 | P78332 | 0 | 0 | 0 | 0 | 0 |
| RBM7 | Q9Y580 | 0 | 0 | 0 | 0 | 0 |
| RBM8A | Q9Y5S9-2 | 1725491.087 | 558067.25 | 687516 | 883199.2 | 716102.797 |
| RBMS1 | P29558-2 | 0 | 0 | 0 | 0 | 0 |
| RBMS2 | Q15434 | 0 | 0 | 0 | 0 | 0 |
| RBMS3 | Q6XE24-3 | 0 | 0 | 0 | 0 | 0 |
| RBMX | P38159 | 1023169.1 | 2869862.8 | 2248100.2 | 480659.225 | 73163.13 |
| RBMX2 | Q9Y388 | 0 | 0 | 0 | 0 | 0 |
| RBP1 | P09455 | 867397.832 | 780845.9 | 775443.25 | 683472.2 | 230489.64 |
| RBP1 | P09455-2 | 0 | 0 | 0 | 0 | 0 |
| RBP4 | P02753 | 0 | 0 | 317903.2 | 2194262.5 | 1364861.5 |
| RBPJ | Q06330-2 | 0 | 0 | 0 | 0 | 0 |
| RBPJ | Q06330 | 0 | 0 | 0 | 0 | 0 |

| Gene | ID | s1_16 | s2_21 | s2_22 | s2_23 | s3_31 |
| --- | --- | --- | --- | --- | --- | --- |
| RBPMS | Q93062-3 | 0 | 0 | 0 | 0 | 0 |
| RBSN | Q9H1K0 | 0 | 0 | 0 | 0 | 0 |
| RBX1 | P62877 | 0 | 194676.78 | 315491.28 | 0 | 0 |
| RCC1 | P18754-2 | 709815.99 | 440415.03 | 404048.94 | 281770.44 | 121740.625 |
| RCC2 | Q9P258 | 826795.15 | 543993.2 | 328406.4 | 281172.5 | 146508.39 |
| RCL1 | Q9Y2P8 | 0 | 0 | 0 | 0 | 0 |
| RCN1 | Q15293 | 1071531.27 | 947896.5 | 1786445.8 | 802638.6 | 165352.69 |
| RCN1 | Q15293-2 | 0 | 0 | 0 | 0 | 0 |
| RCN2 | Q14257-2 | 3060330.46 | 464056.97 | 1288645.4 | 1343923.97 | 980047.05 |
| RCN3 | Q96D15 | 406791.38 | 194360.08 | 704299 | 805690.2 | 392992.88 |
| RCOR1 | Q9UKL0 | 204615.565 | 0 | 135868.95 | 158028.165 | 104469.493 |
| RCOR2 | Q8IZ40 | 27118.742 | 0 | 0 | 0 | 0 |
| RCOR3 | Q9P2K3-2 | 48567.08 | 0 | 177215.73 | 31545.123 | 46074.66 |
| RCSD1 | Q6JBY9 | 0 | 0 | 0 | 0 | 0 |
| RDH11 | Q8TC12-2 | 0 | 0 | 0 | 0 | 0 |
| RDH13 | Q8NBN7 | 0 | 0 | 0 | 0 | 0 |
| RDH13 | Q8NBN7-2 | 0 | 0 | 0 | 0 | 0 |
| RDH14 | Q9HBH5 | 0 | 0 | 0 | 0 | 0 |
| RDX | P35241-5 | 763368.256 | 317789.1 | 516206.88 | 701245.175 | 540959.9 |
| REC8 | O95072-2 | 0 | 0 | 0 | 0 | 0 |
| RECK | O95980 | 0 | 0 | 110853.5 | 0 | 0 |
| RECQL | P46063 | 128133.07 | 274471.25 | 102294.71 | 128519.31 | 27425.03 |
| REEP5 | Q00765 | 0 | 0 | 0 | 0 | 0 |
| RELA | Q04206-2 | 57272.92 | 0 | 102261.59 | 65112.43 | 61508.055 |
| RELCH | Q9P260-2 | 0 | 0 | 0 | 0 | 0 |
| RELL1 | Q8IUW5 | 0 | 0 | 0 | 0 | 0 |
| REPIN1 | Q9BWE0-4 | 0 | 0 | 0 | 0 | 0 |
| REPS1 | Q96D71-2 | 0 | 0 | 0 | 0 | 36349.53 |
| REPS2 | Q8NFH8-3 | 0 | 0 | 0 | 0 | 0 |
| RER1 | O15258 | 0 | 122374.9 | 139735.17 | 0 | 0 |
| RERE | Q9P2R6 | 0 | 0 | 0 | 0 | 0 |
| RETN | Q9HD89 | 0 | 0 | 0 | 0 | 0 |
| RETREG3 | Q86VR2 | 0 | 0 | 0 | 0 | 0 |
| REV1 | Q9UBZ9-2 | 0 | 0 | 0 | 0 | 0 |
| REXO2 | Q9Y3B8-2 | 0 | 0 | 0 | 0 | 0 |
| RFC1 | P35251-2 | 47813.613 | 0 | 121908.46 | 0 | 0 |
| RFC2 | P35250 | 120924.65 | 0 | 81237.83 | 125292.51 | 77709.49 |
| RFC3 | P40938 | 0 | 0 | 120243.43 | 0 | 0 |
| RFC3 | P40938-2 | 0 | 0 | 0 | 0 | 0 |
| RFC4 | P35249 | 252234.242 | 0 | 164988.88 | 143614.55 | 120697.87 |
| RFC5 | P40937-2 | 0 | 0 | 0 | 101439.516 | 0 |
| RFLNA | Q6ZTI6-2 | 0 | 0 | 0 | 0 | 0 |
| RFLNA | Q6ZTI6 | 34207.082 | 0 | 0 | 0 | 0 |

| Gene | ID | s1_16 | s2_21 | s2_22 | s2_23 | s3_31 |
| --- | --- | --- | --- | --- | --- | --- |
| RFTN1 | Q14699 | 0 | 0 | 0 | 0 | 0 |
| RFTN2 | Q52LD8 | 0 | 0 | 0 | 0 | 0 |
| RFX1 | P22670 | 0 | 0 | 0 | 0 | 0 |
| RFX2 | P48378-2 | 0 | 0 | 0 | 0 | 0 |
| RFX3 | P48380-2 | 0 | 11528.032 | 0 | 0 | 0 |
| RGN | Q15493 | 0 | 0 | 0 | 0 | 0 |
| RGS10 | O43665-1 | 0 | 0 | 0 | 0 | 0 |
| RHAG | Q02094 | 0 | 0 | 0 | 0 | 0 |
| RHBDD2 | Q6NTF9-2 | 0 | 0 | 0 | 0 | 0 |
| RHBDD3 | Q9Y3P4 | 0 | 0 | 0 | 0 | 0 |
| RHCE | P18577-10 | 0 | 0 | 0 | 0 | 0 |
| RHEB | Q15382 | 0 | 135395 | 100008.484 | 0 | 0 |
| RHOA | P61586 | 288408 | 751397.75 | 576992.4 | 307562.47 | 269624.94 |
| RHOB | P62745 | 299784.03 | 506963.47 | 864709.44 | 0 | 0 |
| RHOC | P08134 | 398296.363 | 783504.6 | 795283 | 363844.47 | 181215.58 |
| RHOG | P84095 | 0 | 571693.06 | 372246.1 | 0 | 0 |
| RHOJ | Q9H4E5-2 | 0 | 0 | 0 | 0 | 0 |
| RHOT1 | Q8IXI2-2 | 0 | 0 | 0 | 0 | 0 |
| RHOT2 | Q8IXI1 | 0 | 0 | 41379.023 | 39612.195 | 34729.387 |
| RHOT2 | Q8IXI1-2 | 0 | 0 | 0 | 0 | 0 |
| RIC8A | Q9NPQ8-3 | 114135.99 | 98902.58 | 202027.11 | 180620.98 | 138376.8 |
| RIC8A | Q9NPQ8-4 | 114157.62 | 97877.42 | 199932.83 | 180268.1 | 132742.25 |
| RICTOR | Q6R327-3 | 0 | 0 | 0 | 0 | 0 |
| RIDA | P52758 | 249735.83 | 0 | 120635.32 | 0 | 218197.34 |
| RIF1 | Q5UIP0-2 | 110157.22 | 37606.574 | 34984.605 | 32113.21 | 22187.816 |
| RILP | Q96NA2 | 0 | 0 | 0 | 0 | 0 |
| RILPL1 | Q5EBL4-2 | 0 | 0 | 113928.28 | 0 | 0 |
| RIMS2 | Q9UQ26-1 | 0 | 0 | 0 | 0 | 0 |
| RING1 | Q06587-2 | 0 | 0 | 0 | 0 | 0 |
| RING1 | Q06587 | 0 | 0 | 0 | 0 | 0 |
| RINT1 | Q6NUQ1 | 0 | 31018.102 | 32419.39 | 22043.293 | 0 |
| RIOK1 | Q9BRS2 | 0 | 0 | 0 | 0 | 0 |
| RIOK2 | Q9BVS4-2 | 0 | 0 | 52126.707 | 0 | 0 |
| RIOX1 | Q9H6W3 | 0 | 0 | 0 | 0 | 42361.484 |
| RIOX2 | Q8IUF8-2 | 0 | 0 | 0 | 0 | 0 |
| RIPK1 | Q13546 | 0 | 0 | 0 | 0 | 0 |
| RIPK1 | Q13546-2 | 0 | 0 | 0 | 0 | 0 |
| RIPOR1 | Q6ZS17-2 | 0 | 0 | 0 | 0 | 0 |
| RMDN1 | Q96DB5 | 166792.28 | 0 | 106522.234 | 112076.54 | 117807.266 |
| RMDN3 | Q96TC7-2 | 0 | 0 | 0 | 45033.324 | 49178.004 |
| RNASE1 | P07998 | 0 | 0 | 0 | 0 | 0 |
| RNASE3 | P12724 | 0 | 0 | 0 | 0 | 0 |
| RNASEH2A | O75792 | 0 | 0 | 0 | 0 | 0 |

| Gene | ID | s1_16 | s2_21 | s2_22 | s2_23 | s3_31 |
|---|---|---|---|---|---|---|
| RNASEH2C | Q8TDP1 | 0 | 0 | 0 | 0 | 0 |
| RNF114 | Q9Y508-2 | 0 | 0 | 0 | 0 | 0 |
| RNF121 | Q9H920 | 0 | 0 | 50688.715 | 0 | 0 |
| RNF123 | Q5XPI4-2 | 0 | 0 | 0 | 0 | 0 |
| RNF2 | Q99496 | 199668.127 | 0 | 149455.67 | 0 | 0 |
| RNF20 | Q5VTR2 | 183539.54 | 0 | 126024.625 | 131746.143 | 55732.254 |
| RNF213 | Q63HN8-4 | 0 | 0 | 0 | 0 | 0 |
| RNF214 | Q8ND24 | 0 | 0 | 97275.27 | 0 | 0 |
| RNF220 | Q5VTB9-3 | 0 | 0 | 0 | 0 | 0 |
| RNF227 | A6NIN4 | 0 | 0 | 0 | 0 | 0 |
| RNF25 | Q96BH1 | 0 | 0 | 0 | 0 | 0 |
| RNF39 | Q9H2S5 | 0 | 0 | 0 | 0 | 0 |
| RNF40 | O75150-3 | 0 | 0 | 96145.65 | 0 | 0 |
| RNF40 | O75150 | 58642.926 | 0 | 0 | 0 | 0 |
| RNF41 | Q9H4P4-2 | 0 | 0 | 0 | 0 | 0 |
| RNF5 | Q99942 | 0 | 0 | 0 | 0 | 0 |
| RNF7 | Q9UBF6 | 0 | 0 | 68805.24 | 0 | 0 |
| RNF7 | Q9UBF6-4 | 0 | 0 | 0 | 0 | 0 |
| RNGTT | O60942-2 | 0 | 0 | 0 | 0 | 0 |
| RNH1 | P13489 | 329451.918 | 283349.5 | 404059.62 | 421348.4 | 460980.308 |
| RNMT | O43148-2 | 906154.173 | 100589.88 | 270516.44 | 206166 | 99515.81 |
| RNPEP | Q9H4A4 | 307857.78 | 254400.06 | 219227.95 | 264031.16 | 0 |
| RNPS1 | Q15287-2 | 177448.66 | 0 | 447173.2 | 174214.6 | 75210.6 |
| RO60 | P10155 | 331480.204 | 104614.734 | 300842.78 | 263930.56 | 158926.31 |
| RO60 | P10155-3 | 0 | 0 | 0 | 0 | 0 |
| ROBO1 | Q9Y6N7-2 | 231886.14 | 0 | 0 | 0 | 0 |
| ROBO2 | Q9HCK4-2 | 0 | 0 | 0 | 0 | 0 |
| ROCK1 | Q13464 | 0 | 0 | 159307.06 | 144116.05 | 109469.59 |
| ROCK2 | O75116 | 17630.799 | 95312.94 | 125835.695 | 202443.744 | 115940.76 |
| ROMO1 | P60602-2 | 0 | 0 | 0 | 0 | 0 |
| ROR1 | Q01973 | 0 | 0 | 0 | 0 | 0 |
| RP2 | O75695 | 0 | 0 | 0 | 0 | 0 |
| RPA1 | P27694 | 897418.416 | 131754.95 | 515345.22 | 594822.8 | 368649.9 |
| RPA2 | P15927-2 | 667897.75 | 570388.44 | 272446.06 | 361539.53 | 237413.67 |
| RPA3 | P35244 | 893176.077 | 325869.2 | 602126.25 | 456768.3 | 174424.34 |
| RPAP3 | Q9H6T3-2 | 0 | 0 | 84953.305 | 0 | 0 |
| RPE | Q96AT9 | 391668.88 | 0 | 526879.56 | 387720.6 | 200769.47 |
| RPE | Q96AT9-2 | 0 | 0 | 0 | 0 | 0 |
| RPF1 | Q9H9Y2 | 0 | 0 | 0 | 0 | 0 |
| RPF2 | Q9H7B2 | 0 | 0 | 65813.69 | 115575.43 | 76320.766 |
| RPGR | Q92834-2 | 0 | 0 | 0 | 0 | 0 |
| RPIA | P49247 | 0 | 0 | 40121.06 | 0 | 0 |
| RPL10 | P27635 | 331911.78 | 1846016.14 | 530966.484 | 716468.954 | 649355.855 |

| Gene | ID | s1_16 | s2_21 | s2_22 | s2_23 | s3_31 |
|---|---|---|---|---|---|---|
| RPL10A | P62906 | 231659.85 | 1116047.6 | 806714.1 | 186214.22 | 143512.38 |
| RPL11 | P62913 | 916967.41 | 3465016 | 825264.44 | 569002.136 | 343068.92 |
| RPL12 | P30050 | 1497664.3 | 1409412.42 | 2171475.5 | 1128139.2 | 441928.47 |
| RPL13 | P26373 | 1111546.1 | 809516.56 | 674590.17 | 167843.839 | 0 |
| RPL13A | P40429 | 1258049.24 | 2997544.7 | 1788451.69 | 1794145.38 | 1002302.13 |
| RPL14 | P50914 | 1397623.55 | 1218381.23 | 1506274.43 | 1365334.76 | 848797.17 |
| RPL15 | P61313 | 259677.786 | 746550.75 | 510225.73 | 454870.346 | 531793.202 |
| RPL17 | P18621-3 | 2478414.63 | 482620.205 | 1934292.038 | 2446762.025 | 1489974.274 |
| RPL18 | Q07020-2 | 2098799.46 | 2689271.7 | 2153938.5 | 945173.64 | 294671.93 |
| RPL18A | Q02543 | 863236.8 | 922336.95 | 472534.75 | 251590.425 | 125019.51 |
| RPL19 | P84098 | 498614.53 | 1241210.54 | 545215.1 | 0 | 0 |
| RPL21 | P46778 | 1009860.28 | 1274694.4 | 1307123.84 | 694601.89 | 475493.29 |
| RPL22 | P35268 | 1231219.3 | 554820.56 | 1504722 | 1367738.9 | 905995.56 |
| RPL23 | P62829 | 2760356.37 | 2846780.36 | 3269454.3 | 2122742.11 | 950457.63 |
| RPL23A | P62750 | 412051.53 | 8044099 | 390898.88 | 603830.1 | 476062.7 |
| RPL24 | P83731 | 806588.7 | 768224.1 | 783158.44 | 160952.52 | 0 |
| RPL26 | P61254 | 0 | 1218125 | 362094.22 | 144073.53 | 0 |
| RPL27 | P61353 | 185031.72 | 1213972.1 | 737292.8 | 143125.45 | 0 |
| RPL27A | P46776 | 617364.25 | 1013686.94 | 360625.16 | 98874.695 | 0 |
| RPL28 | P46779-2 | 565445.5 | 404040.06 | 219596.2 | 0 | 93066.02 |
| RPL29 | P47914 | 0 | 0 | 0 | 0 | 0 |
| RPL3 | P39023 | 1575969.46 | 1733543.78 | 2611949.48 | 2692589.5 | 2201849.57 |
| RPL30 | P62888 | 0 | 1702519.8 | 1525501.2 | 831721.4 | 0 |
| RPL31 | P62899 | 881686.6 | 1449644.5 | 880079.8 | 724346.1 | 199407.12 |
| RPL31 | P62899-2 | 203594.52 | 0 | 0 | 0 | 0 |
| RPL32 | P62910 | 408109.16 | 600638.9 | 483292.88 | 107537.46 | 69310.98 |
| RPL34 | P49207 | 712281.9 | 0 | 0 | 0 | 0 |
| RPL35 | P42766 | 757451.74 | 489653.66 | 556760 | 389215.72 | 147151.75 |
| RPL35A | P18077 | 323729.06 | 607236.56 | 194836.44 | 0 | 0 |
| RPL36 | Q9Y3U8 | 228158.06 | 413156.1 | 367409.06 | 0 | 0 |
| RPL36A | P83881 | 0 | 0 | 0 | 0 | 0 |
| RPL37A | P61513 | 352701.84 | 1238131.1 | 385140.25 | 67983.91 | 97092.46 |
| RPL38 | P63173 | 211889.01 | 0 | 205220.62 | 119669.8 | 0 |
| RPL39P5 | Q59GN2 | 0 | 0 | 0 | 0 | 0 |
| RPL3L | Q92901 | 938252.25 | 700478.1 | 165894.5 | 0 | 0 |
| RPL4 | P36578 | 1013550.57 | 1160345.81 | 1792204.43 | 1216048.13 | 820069.136 |
| RPL5 | P46777 | 1376758.634 | 538625.87 | 1025603.94 | 1095110.21 | 543563.06 |
| RPL6 | Q02878 | 863390.266 | 378356.824 | 736188.666 | 967589.06 | 1094491.914 |
| RPL7 | P18124 | 745779.19 | 1013530.867 | 636469.75 | 428118.73 | 245261.42 |
| RPL7A | P62424 | 1711328.81 | 751794.41 | 1289715.4 | 449832.5 | 184282.6 |
| RPL7L1 | Q6DKI1 | 0 | 0 | 0 | 0 | 0 |
| RPL8 | P62917 | 529281 | 475780.51 | 415570.726 | 589784.313 | 558485 |
| RPL9 | P32969 | 2184072.33 | 261410.311 | 1083803.691 | 2156833 | 2248162.77 |

| Gene | ID | s1_16 | s2_21 | s2_22 | s2_23 | s3_31 |
| --- | --- | --- | --- | --- | --- | --- |
| RPLP0 | P05388 | 4265908.76 | 1185168.38 | 5976602.74 | 4906747.332 | 4027099.75 |
| RPLP1 | P05386 | 1648280.285 | 540601.6 | 2178185 | 2079286.4 | 1499327.2 |
| RPLP2 | P05387 | 2393364.977 | 2872040.086 | 4675077 | 1135908.797 | 336152.16 |
| RPN1 | P04843 | 565522.238 | 501392.79 | 967481.09 | 825313.92 | 764390.55 |
| RPN2 | P04844 | 449047.348 | 617247.372 | 722998.287 | 642340.28 | 586635.35 |
| RPP30 | P78346-2 | 0 | 0 | 66260.72 | 0 | 0 |
| RPRD1A | Q96P16 | 978334.937 | 0 | 403092.28 | 0 | 0 |
| RPRD1B | Q9NQG5 | 938097.367 | 250640.7 | 625064.56 | 358752.06 | 170296.31 |
| RPRD2 | Q5VT52-2 | 0 | 0 | 0 | 0 | 0 |
| RPRD2 | Q5VT52-3 | 26252.088 | 52454.926 | 0 | 47371.8 | 0 |
| RPS10 | P46783 | 1668991.12 | 1115246.8 | 2145558.184 | 799823.56 | 213622.81 |
| RPS11 | P62280 | 1098483.02 | 783805.98 | 737418.45 | 882293.61 | 461189.292 |
| RPS12 | P25398 | 1141992.411 | 956487.6 | 833709.25 | 957143.923 | 342486.62 |
| RPS13 | P62277 | 1745525.16 | 451633.09 | 1611764.62 | 1274910.4 | 1615989.82 |
| RPS14 | P62263 | 1081567.6 | 987429.94 | 1082836.5 | 392857.5 | 24813.45 |
| RPS15 | P62841 | 1277978.723 | 224508.08 | 902601.1 | 1080563.48 | 930686.56 |
| RPS15A | P62244 | 904707.31 | 1887671.9 | 697387.3 | 803341.3 | 558898 |
| RPS16 | P62249 | 1041349.7 | 1748194.9 | 2594702.5 | 373951.56 | 0 |
| RPS17 | P08708 | 1910616.426 | 195026.28 | 2305254.774 | 2765168.44 | 2483728.83 |
| RPS18 | P62269 | 408068.25 | 901096.44 | 745410.3 | 110411.164 | 0 |
| RPS19 | P39019 | 0 | 904116.3 | 495614.7 | 158079.11 | 0 |
| RPS2 | P15880 | 1020629.56 | 891236.14 | 1190445.96 | 1273993.443 | 934796.25 |
| RPS20 | P60866 | 0 | 2211900 | 2341738.8 | 201783.02 | 0 |
| RPS20 | P60866-2 | 634872.94 | 0 | 0 | 0 | 0 |
| RPS21 | P63220 | 269324.66 | 447340.647 | 379325.78 | 175928.2 | 39253.363 |
| RPS23 | P62266 | 935535.54 | 570569.06 | 402887.56 | 516648.878 | 375671.924 |
| RPS24 | P62847-2 | 1884002.68 | 863501.8 | 986496.25 | 977329.464 | 586880.99 |
| RPS25 | P62851 | 0 | 1006832.94 | 759910.7 | 167579.06 | 0 |
| RPS26 | P62854 | 350020.78 | 246734.05 | 1178316 | 1132743.1 | 0 |
| RPS27 | P42677 | 671452.06 | 1822377.1 | 1405786.9 | 0 | 0 |
| RPS27A | P62979 | 13090252 | 43613305 | 27873848.06 | 6640571.3 | 1557939.9 |
| RPS27L | Q71UM5 | 477816.56 | 0 | 1685995.8 | 0 | 0 |
| RPS28 | P62857 | 0 | 1311223.5 | 2311439.2 | 0 | 0 |
| RPS29 | P62273 | 0 | 0 | 0 | 0 | 0 |
| RPS3 | P23396 | 2326866.22 | 1408533.087 | 2260813.376 | 2318423.615 | 1817133.168 |
| RPS3A | P61247 | 3184695.51 | 743615.92 | 2696384.2 | 2521675.86 | 2825944.55 |
| RPS4X | P62701 | 1662994.53 | 842169.417 | 1445320.48 | 1050225.16 | 969055.615 |
| RPS4Y1 | P22090 | 319813.84 | 1174810 | 380251.4 | 169311.66 | 46676.203 |
| RPS5 | P46782 | 969800.507 | 363220.032 | 797499.56 | 657218.8 | 578601.91 |
| RPS6 | P62753 | 741672.11 | 355048.05 | 421295.38 | 489747.104 | 577472.134 |
| RPS6KA1 | Q15418-2 | 0 | 0 | 0 | 0 | 0 |
| RPS6KA3 | P51812 | 0 | 0 | 137264.6 | 0 | 0 |
| RPS6KB1 | P23443-2 | 0 | 0 | 0 | 0 | 0 |

| Gene | ID | s1_16 | s2_21 | s2_22 | s2_23 | s3_31 |
|---|---|---|---|---|---|---|
| RPS7 | P62081 | 3242791.38 | 561704.25 | 2412149.5 | 2765025.595 | 2525469.8 |
| RPS8 | P62241 | 1639574.585 | 1497454.54 | 1576196.44 | 915202.86 | 409540.04 |
| RPS9 | P46781 | 484530.22 | 898438.13 | 1140444.02 | 141718.48 | 0 |
| RPSA | P08865 | 3128558.97 | 1108572.07 | 2723241.16 | 2602943.27 | 1634953.97 |
| RPTOR | Q8N122-3 | 0 | 0 | 0 | 0 | 0 |
| RPUSD2 | Q8IZ73 | 66934.43 | 0 | 57178.492 | 0 | 0 |
| RRAGA | Q7L523 | 0 | 0 | 0 | 0 | 0 |
| RRAGC | Q9HB90 | 0 | 0 | 105879.17 | 104358.016 | 51297.402 |
| RRAGD | Q9NQL2 | 0 | 0 | 0 | 0 | 0 |
| RRAS | P10301 | 0 | 0 | 274479.72 | 189117.7 | 0 |
| RRAS2 | P62070-3 | 0 | 173079.11 | 212211.78 | 189117.7 | 0 |
| RRBP1 | Q9P2E9 | 561375.512 | 775357.917 | 953912.056 | 533960.922 | 305531.094 |
| RRM1 | P23921 | 514139.22 | 196167.98 | 254630.52 | 404051.25 | 225612.62 |
| RRM2 | P31350-2 | 0 | 0 | 149990.94 | 0 | 0 |
| RRM2B | Q7LG56-6 | 0 | 0 | 0 | 0 | 0 |
| RRP12 | Q5JTH9-2 | 0 | 0 | 27314.918 | 20614.312 | 0 |
| RRP15 | Q9Y3B9 | 0 | 0 | 0 | 0 | 0 |
| RRP1B | Q14684-2 | 91010.664 | 44885.953 | 60441.754 | 112752.6 | 77390.336 |
| RRP7A | Q9Y3A4 | 0 | 0 | 0 | 0 | 0 |
| RRP9 | O43818 | 0 | 0 | 185420.31 | 0 | 0 |
| RRS1 | Q15050 | 0 | 0 | 0 | 0 | 0 |
| RSBN1 | Q5VWQ0 | 0 | 0 | 0 | 0 | 0 |
| RSBN1L | Q6PCB5 | 0 | 0 | 0 | 0 | 0 |
| RSC1A1 | Q92681 | 0 | 0 | 0 | 0 | 0 |
| RSF1 | Q96T23-2 | 151421.206 | 189740.72 | 110225.89 | 61128.176 | 0 |
| RSL1D1 | O76021 | 0 | 499450.38 | 1119154 | 0 | 0 |
| RSL24D1 | Q9UHA3 | 0 | 0 | 0 | 0 | 0 |
| RSRC2 | Q7L4I2-2 | 0 | 0 | 0 | 0 | 0 |
| RSU1 | Q15404 | 512735.9 | 598722.8 | 657594.5 | 591901.44 | 458899.78 |
| RSU1 | Q15404-2 | 0 | 0 | 0 | 0 | 0 |
| RTCA | O00442-2 | 113936.26 | 0 | 71343.54 | 132513.19 | 108838.31 |
| RTCB | Q9Y3I0 | 485260.931 | 592466.94 | 395731.1 | 444799.192 | 473885.006 |
| RTF1 | Q92541 | 48294.355 | 0 | 104315 | 0 | 84728.2 |
| RTF2 | Q9BY42 | 0 | 0 | 0 | 0 | 0 |
| RTKN | Q9BST9-2 | 0 | 0 | 0 | 0 | 0 |
| RTKN | Q9BST9 | 0 | 0 | 0 | 0 | 0 |
| RTL1 | A6NKG5 | 0 | 0 | 0 | 0 | 0 |
| RTN1 | Q16799 | 0 | 0 | 78170.91 | 139895.36 | 0 |
| RTN1 | Q16799-3 | 0 | 0 | 0 | 0 | 0 |
| RTN1 | Q16799-2 | 0 | 0 | 0 | 0 | 0 |
| RTN2 | O75298 | 0 | 0 | 75683.95 | 0 | 157875.9 |
| RTN2 | O75298-3 | 0 | 37450.426 | 29434.818 | 55929.71 | 64698.14 |
| RTN3 | O95197-2 | 0 | 0 | 213521.06 | 42678.46 | 0 |

| Gene | ID | s1_16 | s2_21 | s2_22 | s2_23 | s3_31 |
|---|---|---|---|---|---|---|
| RTN3 | O95197-3 | 0 | 0 | 0 | 0 | 0 |
| RTN4 | Q9NQC3 | 386522.21 | 557063.65 | 718940.25 | 1057406.186 | 1429074.55 |
| RTN4 | Q9NQC3-2 | 392473.61 | 551051.55 | 730599.29 | 1014809.45 | 1349542.73 |
| RTN4 | Q9NQC3-3 | 54599.58 | 236003.86 | 194674.7 | 327932 | 235497.44 |
| RTN4IP1 | Q8WWV3-2 | 0 | 0 | 0 | 0 | 0 |
| RTRAF | Q9Y224 | 883250.49 | 223898.503 | 620309.44 | 611031.983 | 427420.74 |
| RUFY1 | Q96T51 | 0 | 0 | 0 | 0 | 0 |
| RUNX1T1 | Q06455-2 | 0 | 0 | 0 | 0 | 0 |
| RUSF1 | Q96GQ5 | 0 | 0 | 46814.875 | 0 | 0 |
| RUVBL1 | Q9Y265 | 1478486.63 | 453244 | 888606.75 | 699888.25 | 464594.16 |
| RUVBL2 | Q9Y230 | 633854.93 | 300419.98 | 488499.37 | 341179.357 | 287680.318 |
| RUVBL2 | Q9Y230-2 | 0 | 0 | 0 | 0 | 0 |
| RXRA | P19793-2 | 0 | 0 | 41690.613 | 0 | 0 |
| RXRB | P28702-3 | 0 | 0 | 38059.527 | 0 | 0 |
| RYR1 | P21817-2 | 0 | 38657.79 | 32604.62 | 43014.848 | 42421.56 |
| RYR3 | Q15413-2 | 0 | 0 | 30381.521 | 0 | 46020.35 |
| S100A1 | P23297 | 0 | 172805.39 | 1164411.6 | 922857.6 | 65799.555 |
| S100A10 | P60903 | 99175.695 | 489301.04 | 652153.85 | 379029 | 124439.085 |
| S100A11 | P31949 | 1021951.766 | 314707.16 | 768292.88 | 1660760.8 | 1276534.43 |
| S100A12 | P80511 | 0 | 0 | 0 | 0 | 0 |
| S100A13 | Q99584 | 0 | 0 | 76829.62 | 0 | 0 |
| S100A16 | Q96FQ6 | 0 | 0 | 0 | 0 | 0 |
| S100A3 | P33764 | 0 | 0 | 0 | 0 | 0 |
| S100A4 | P26447 | 0 | 0 | 205763.22 | 0 | 0 |
| S100A6 | P06703 | 0 | 0 | 0 | 46846.61 | 89104.92 |
| S100A7 | P31151 | 0 | 0 | 0 | 0 | 0 |
| S100A7L2 | Q5SY68 | 0 | 0 | 0 | 0 | 0 |
| S100A8 | P05109 | 0 | 0 | 0 | 0 | 0 |
| S100A9 | P06702 | 469980.59 | 0 | 233036.83 | 0 | 45824.27 |
| S100B | P04271 | 75437.78 | 364680.1 | 758586.44 | 650488.06 | 649636.5 |
| S100P | P25815 | 0 | 0 | 0 | 0 | 0 |
| SAA1 | P0DJI8 | 0 | 0 | 0 | 0 | 0 |
| SAAL1 | Q96ER3 | 0 | 0 | 0 | 0 | 0 |
| SACM1L | Q9NTJ5 | 0 | 42768.25 | 146064.879 | 175322.254 | 154128.003 |
| SACS | Q9NZJ4-2 | 0 | 0 | 0 | 0 | 93908.19 |
| SACS | Q9NZJ4 | 0 | 0 | 19552.936 | 30028.979 | 28297.092 |
| SAE1 | Q9UBE0 | 866973.48 | 303803.03 | 307952.94 | 414435.5 | 252541.27 |
| SAE1 | Q9UBE0-2 | 0 | 0 | 0 | 0 | 0 |
| SAFB | Q15424-3 | 478926.92 | 2116722.5 | 439171.63 | 306983.22 | 268936.29 |
| SAFB2 | Q14151 | 305796.21 | 397979.1 | 322741.54 | 234140.192 | 208404.49 |
| SALL1 | Q9NSC2-2 | 0 | 0 | 0 | 0 | 0 |
| SAMD1 | Q6SPF0 | 0 | 0 | 0 | 0 | 0 |
| SAMD4A | Q9UPU9-2 | 0 | 0 | 0 | 0 | 0 |

| Gene | ID | s1_16 | s2_21 | s2_22 | s2_23 | s3_31 |
|---|---|---|---|---|---|---|
| SAMD4B | Q5PRF9 | 0 | 0 | 0 | 0 | 0 |
| SAMHD1 | Q9Y3Z3 | 0 | 0 | 88718.32 | 169420.64 | 139590.02 |
| SAMM50 | Q9Y512 | 8188.4595 | 79245.39 | 86120.762 | 98027.931 | 110469.196 |
| SAP130 | Q9H0E3-2 | 0 | 0 | 0 | 0 | 0 |
| SAP130 | Q9H0E3-3 | 0 | 0 | 0 | 0 | 0 |
| SAP18 | O00422-2 | 474961.836 | 0 | 486047.8 | 423259.9 | 367966.5 |
| SAP30 | O75446 | 0 | 0 | 0 | 0 | 0 |
| SAP30BP | Q9UHR5-2 | 0 | 0 | 77482.305 | 0 | 0 |
| SAR1A | Q9NR31 | 397170.6 | 116898.13 | 431951.88 | 386840.9 | 623624.7 |
| SAR1A | Q9NR31-2 | 0 | 0 | 0 | 0 | 0 |
| SAR1B | Q9Y6B6 | 0 | 0 | 67069.875 | 0 | 103248.56 |
| SARDH | Q9UL12 | 0 | 0 | 101422.12 | 0 | 0 |
| SARDH | Q9UL12-2 | 0 | 0 | 0 | 0 | 0 |
| SARNP | P82979 | 0 | 1311370.1 | 1202922 | 178009.81 | 50894.95 |
| SARS1 | P49591 | 204469.45 | 597312.44 | 241746.34 | 283958.44 | 398801.53 |
| SARS2 | Q9NP81 | 260440.94 | 0 | 306301 | 0 | 0 |
| SART1 | O43290 | 248478.34 | 131175.69 | 66519.08 | 88717.78 | 85650.35 |
| SART3 | Q15020-4 | 71944.55 | 391551.4 | 176562.33 | 90225.06 | 0 |
| SASH1 | O94885 | 0 | 0 | 0 | 0 | 0 |
| SASH3 | O75995 | 0 | 0 | 0 | 0 | 0 |
| SAT2 | Q96F10 | 0 | 0 | 0 | 0 | 0 |
| SBDS | Q9Y3A5 | 0 | 0 | 233867.86 | 399148.12 | 230043.97 |
| SBF1 | O95248-4 | 0 | 0 | 0 | 0 | 0 |
| SBNO1 | A3KN83-2 | 0 | 0 | 0 | 0 | 0 |
| SBSN | Q6UWP8 | 0 | 0 | 0 | 0 | 0 |
| SBSPON | Q8IVN8 | 0 | 0 | 0 | 0 | 0 |
| SCAF1 | Q9H7N4 | 0 | 0 | 0 | 0 | 0 |
| SCAF4 | O95104-2 | 252080.81 | 101221.35 | 453663.08 | 62829.816 | 0 |
| SCAF8 | Q9UPN6-2 | 82813.65 | 98256.695 | 357102.16 | 74824.64 | 0 |
| SCAI | Q8N9R8-2 | 0 | 0 | 0 | 0 | 0 |
| SCAMP1 | O15126 | 0 | 0 | 0 | 0 | 0 |
| SCAMP2 | O15127 | 0 | 0 | 0 | 0 | 0 |
| SCAMP3 | O14828 | 0 | 0 | 0 | 0 | 0 |
| SCAMP4 | Q969E2-2 | 0 | 0 | 0 | 0 | 0 |
| SCARA3 | Q6AZY7 | 0 | 0 | 37545.91 | 0 | 0 |
| SCARA5 | Q6ZMJ2-2 | 0 | 0 | 20009.098 | 0 | 0 |
| SCARB2 | Q14108 | 0 | 207398.5 | 147891.72 | 266224 | 200654.62 |
| SCCPDH | Q8NBX0 | 304890.12 | 0 | 170114.47 | 222827.7 | 262902.66 |
| SCD5 | Q86SK9-2 | 0 | 0 | 0 | 0 | 0 |
| SCEL | O95171-2 | 0 | 0 | 0 | 0 | 0 |
| SCFD1 | Q8WVM8 | 310006.49 | 326838.967 | 418308.825 | 424207.22 | 264200.89 |
| SCFD2 | Q8WU76-2 | 0 | 0 | 62623.455 | 15214.754 | 72374.875 |
| SCGB2A1 | O75556 | 0 | 0 | 0 | 0 | 0 |

| Gene | ID | s1_16 | s2_21 | s2_22 | s2_23 | s3_31 |
|---|---|---|---|---|---|---|
| SCIN | Q9Y6U3 | 183196.39 | 0 | 256663.67 | 0 | 0 |
| SCIN | Q9Y6U3-3 | 0 | 0 | 0 | 0 | 0 |
| SCLY | Q96I15 | 99612.69 | 0 | 0 | 0 | 0 |
| SCML2 | Q9UQR0 | 0 | 0 | 0 | 0 | 0 |
| SCN1B | Q07699 | 0 | 0 | 0 | 0 | 0 |
| SCN7A | Q01118 | 0 | 0 | 0 | 31196.693 | 38066.754 |
| SCOC | Q9UIL1-2 | 0 | 0 | 0 | 0 | 0 |
| SCP2 | P22307-8 | 0 | 146603.27 | 230508.92 | 0 | 0 |
| SCP2 | P22307 | 0 | 0 | 0 | 0 | 0 |
| SCPEP1 | Q9HB40 | 123880.6 | 0 | 78466.266 | 107738.484 | 79816.516 |
| SCPEP1 | Q9HB40-2 | 0 | 0 | 0 | 0 | 0 |
| SCRIB | Q14160-3 | 0 | 29679.795 | 200021.799 | 33608.57 | 0 |
| SCRN1 | Q12765-2 | 384218.16 | 281554.56 | 421321.16 | 418124.66 | 404947.5 |
| SCRN2 | Q96FV2-2 | 0 | 0 | 0 | 124542.29 | 0 |
| SCRN3 | Q0VDG4-2 | 0 | 0 | 0 | 0 | 124618.055 |
| SCUBE3 | Q8IX30-2 | 0 | 0 | 0 | 0 | 0 |
| SCYL1 | Q96KG9-2 | 0 | 0 | 0 | 0 | 0 |
| SCYL1 | Q96KG9-6 | 0 | 0 | 0 | 0 | 0 |
| SCYL2 | Q6P3W7 | 0 | 0 | 0 | 0 | 0 |
| SDC1 | P18827 | 0 | 0 | 0 | 0 | 0 |
| SDC2 | P34741 | 0 | 0 | 0 | 0 | 0 |
| SDCBP | O00560-2 | 147365.52 | 0 | 114307.54 | 416824.53 | 428460.93 |
| SDCBP2 | Q9H190 | 0 | 0 | 0 | 0 | 0 |
| SDF2 | Q99470 | 0 | 0 | 0 | 0 | 0 |
| SDF2L1 | Q9HCN8 | 212331.03 | 0 | 106741.75 | 0 | 0 |
| SDF4 | Q9BRK5 | 0 | 0 | 124422.57 | 168230.81 | 82660.78 |
| SDHA | P31040 | 416351.85 | 554181.325 | 359526.38 | 438471.31 | 351544.66 |
| SDHA | P31040-2 | 0 | 0 | 0 | 21874.521 | 25402.402 |
| SDHB | P21912 | 59054.06 | 441719.44 | 403188.38 | 309060.436 | 59645.77 |
| SDHC | Q99643-3 | 0 | 0 | 0 | 0 | 0 |
| SDK2 | Q58EX2-2 | 0 | 0 | 0 | 0 | 0 |
| SDK2 | Q58EX2-3 | 0 | 44891.32 | 54810.12 | 39388.37 | 0 |
| SDR16C5 | Q8N3Y7 | 0 | 0 | 0 | 0 | 0 |
| SDR39U1 | Q9NRG7 | 0 | 0 | 26969.303 | 0 | 50064.07 |
| SEC11A | P67812-3 | 0 | 39550.273 | 175873.784 | 92132.2 | 26927.195 |
| SEC13 | P55735-3 | 721289.04 | 1763416.04 | 1177245.49 | 911824.36 | 756850.26 |
| SEC14L3 | Q9UDX4 | 0 | 0 | 0 | 0 | 0 |
| SEC16A | O15027-2 | 5251.861 | 127639.066 | 120966.903 | 78761.982 | 102763.18 |
| SEC22A | Q96IW7 | 0 | 0 | 0 | 0 | 0 |
| SEC22B | O75396 | 638659.58 | 1835880.11 | 1090963.85 | 491664.51 | 181737.01 |
| SEC23A | Q15436 | 325826.65 | 328801.51 | 627215.61 | 550521.377 | 523974.254 |
| SEC23IP | Q9Y6Y8 | 0 | 0 | 0 | 0 | 0 |
| SEC23IP | Q9Y6Y8-2 | 38834.55 | 0 | 0 | 63881.535 | 0 |

| Gene | ID | s1_16 | s2_21 | s2_22 | s2_23 | s3_31 |
|---|---|---|---|---|---|---|
| SEC24A | O95486 | 0 | 67576.766 | 60986.234 | 35618.973 | 0 |
| SEC24B | O95487-2 | 0 | 87441.036 | 125797.576 | 94577.281 | 56310.4 |
| SEC24C | P53992 | 0 | 108014.168 | 216459.36 | 221268.47 | 252195.814 |
| SEC24D | O94855-2 | 34133.78 | 511723.26 | 457515.608 | 307258.386 | 106622.86 |
| SEC31A | O94979-2 | 204422.07 | 356037.96 | 429994.76 | 498035.505 | 429078.005 |
| SEC31A | O94979-10 | 43352.836 | 21254.258 | 29512.459 | 0 | 0 |
| SEC61A1 | P61619 | 0 | 116205.33 | 319684.75 | 136301.44 | 65480.867 |
| SEC61B | P60468 | 0 | 261677.11 | 169494.66 | 0 | 0 |
| SEC61G | P60059 | 0 | 0 | 0 | 0 | 0 |
| SEC62 | Q99442 | 0 | 0 | 0 | 0 | 0 |
| SEC63 | Q9UGP8 | 0 | 34567.387 | 38746.727 | 38034.004 | 0 |
| SEH1L | Q96EE3-1 | 160460.59 | 97708.3 | 306284.884 | 201003.895 | 100647.52 |
| SEL1L | Q9UBV2 | 82151.32 | 112397.941 | 133123.335 | 183771.342 | 137312.558 |
| SELENBP1 | Q13228 | 520083.5 | 448463.75 | 520338.9 | 488728.97 | 470836.28 |
| SELENBP1 | Q13228-4 | 19129.244 | 0 | 0 | 0 | 0 |
| SELENBP1 | Q13228-2 | 0 | 0 | 0 | 0 | 0 |
| SELENOF | O60613 | 0 | 267999.84 | 275058.5 | 0 | 0 |
| SELENOH | Q8IZQ5 | 83104.125 | 0 | 116107.42 | 0 | 0 |
| SELENOI | Q9C0D9 | 0 | 0 | 0 | 0 | 0 |
| SELENOW | P63302 | 0 | 0 | 0 | 243600.92 | 0 |
| SELP | P16109 | 0 | 0 | 0 | 0 | 0 |
| SEMA3C | Q99985 | 0 | 0 | 0 | 0 | 0 |
| SEMA6D | Q8NFY4-3 | 0 | 0 | 0 | 0 | 0 |
| SEMG1 | P04279-2 | 0 | 0 | 0 | 0 | 0 |
| SEMG2 | Q02383 | 0 | 0 | 0 | 0 | 0 |
| SENP1 | Q9P0U3-2 | 0 | 0 | 0 | 0 | 0 |
| SENP3 | Q9H4L4 | 20552.287 | 0 | 0 | 0 | 0 |
| SENP8 | Q96LD8 | 0 | 0 | 0 | 0 | 0 |
| SEPHS1 | P49903 | 732852.184 | 275498.8 | 355977.8 | 269160.34 | 239836.03 |
| SEPHS1 | P49903-3 | 0 | 0 | 0 | 0 | 0 |
| SEPTIN10 | Q9P0V9-2 | 240980.4 | 209466.52 | 217179.12 | 231001.06 | 120936.62 |
| SEPTIN11 | Q9NVA2 | 1578107.34 | 437823.104 | 1349895.4 | 1637526.24 | 1533888.314 |
| SEPTIN2 | Q15019-2 | 2331985.33 | 1589153.49 | 2027489.166 | 1446084.67 | 755260.37 |
| SEPTIN3 | Q9UH03-2 | 0 | 0 | 0 | 0 | 0 |
| SEPTIN4 | O43236-2 | 0 | 0 | 77351.17 | 112399.99 | 106559.95 |
| SEPTIN5 | Q99719 | 291962.078 | 182025.48 | 420916.36 | 162336.78 | 96941.305 |
| SEPTIN5 | Q99719-2 | 0 | 0 | 0 | 0 | 0 |
| SEPTIN6 | Q14141-2 | 805256.224 | 1169086.8 | 508088.464 | 382296.9 | 144280.5 |
| SEPTIN7 | Q16181-2 | 2277028.205 | 703204.28 | 2204905.35 | 2229991.125 | 1870624.84 |
| SEPTIN8 | Q92599-2 | 687912.57 | 866767.2 | 382043.22 | 500225.88 | 391690.8 |
| SEPTIN9 | Q9UHD8-5 | 1541072.21 | 1257958.6 | 977708.213 | 1265618.17 | 949501.88 |
| SERBP1 | Q8NC51 | 0 | 685882.9 | 2214301 | 730846.7 | 0 |
| SERBP1 | Q8NC51-3 | 204605.648 | 387848.5 | 1736352.1 | 941077.8 | 1262391.4 |

| Gene | ID | s1_16 | s2_21 | s2_22 | s2_23 | s3_31 |
| --- | --- | --- | --- | --- | --- | --- |
| SERINC1 | Q9NRX5 | 0 | 0 | 0 | 0 | 0 |
| SERPINA1 | P01009 | 337660.9 | 1697464.2 | 1853037.38 | 16807631.44 | 3592521.12 |
| SERPINA10 | Q9UK55 | 0 | 0 | 0 | 0 | 0 |
| SERPINA3 | P01011 | 189707.11 | 0 | 157151.25 | 175893.72 | 105981.98 |
| SERPINA4 | P29622 | 0 | 0 | 0 | 323621.56 | 236038.16 |
| SERPINA5 | P05154 | 0 | 0 | 90398.99 | 163273.3 | 63601.363 |
| SERPINA6 | P08185 | 0 | 0 | 0 | 493178.56 | 102853.695 |
| SERPINA7 | P05543 | 0 | 0 | 0 | 0 | 0 |
| SERPINB1 | P30740 | 0 | 0 | 102227.055 | 128532.21 | 0 |
| SERPINB10 | P48595 | 0 | 0 | 0 | 0 | 0 |
| SERPINB12 | Q96P63-2 | 78850.945 | 0 | 0 | 0 | 26786.93 |
| SERPINB13 | Q9UIV8 | 0 | 0 | 0 | 0 | 0 |
| SERPINB14 | P01012 | 0 | 0 | 0 | 0 | 0 |
| SERPINB2 | P05120 | 0 | 0 | 0 | 0 | 0 |
| SERPINB3 | P29508 | 294500.43 | 0 | 0 | 0 | 0 |
| SERPINB3 | P29508-2 | 0 | 0 | 0 | 0 | 0 |
| SERPINB4 | P48594 | 242453.227 | 0 | 0 | 0 | 0 |
| SERPINB5 | P36952 | 0 | 0 | 0 | 0 | 0 |
| SERPINB6 | P35237 | 194496.25 | 342715.72 | 282443.72 | 297214.34 | 158256.77 |
| SERPINB7 | O75635-2 | 0 | 0 | 0 | 0 | 0 |
| SERPINB9 | P50453 | 0 | 0 | 132194.72 | 134370.58 | 0 |
| SERPINC1 | P01008 | 0 | 0 | 173732.08 | 767838.1 | 268850.84 |
| SERPIND1 | P05546 | 0 | 0 | 59713.28 | 326645.06 | 131709.02 |
| SERPINE1 | P05121-2 | 0 | 0 | 0 | 0 | 0 |
| SERPINE2 | P07093-2 | 0 | 0 | 0 | 0 | 0 |
| SERPINF1 | P36955 | 336673.44 | 425846.6 | 424426.03 | 401886.88 | 122067.02 |
| SERPINF2 | P08697 | 0 | 0 | 72301.836 | 515798.4 | 329439.06 |
| SERPINF2 | P08697-2 | 0 | 0 | 37994.12 | 0 | 27095.812 |
| SERPING1 | P05155-2 | 0 | 0 | 97890.625 | 233934.77 | 90732.12 |
| SERPINH1 | P50454 | 5724463.92 | 6381830.8 | 8562177.855 | 5409420.74 | 3371452.72 |
| SERPINI1 | Q99574 | 0 | 0 | 0 | 0 | 0 |
| SESN1 | Q9Y6P5-2 | 0 | 0 | 0 | 0 | 0 |
| SESN3 | P58005-3 | 0 | 0 | 0 | 0 | 0 |
| SESTD1 | Q86VW0 | 0 | 0 | 0 | 0 | 0 |
| SET | Q01105 | 6566630 | 3334075.8 | 4179739.5 | 2399059.8 | 1410269.8 |
| SET | Q01105-2 | 7088590.37 | 3334075.8 | 3777438.2 | 2348858.2 | 1426970.6 |
| SETD1A | O15047 | 0 | 0 | 0 | 0 | 0 |
| SETD2 | Q9BYW2-2 | 0 | 0 | 0 | 0 | 0 |
| SETD3 | Q86TU7 | 0 | 0 | 0 | 0 | 0 |
| SETD7 | Q8WTS6 | 0 | 0 | 212399.9 | 331793.28 | 283792.6 |
| SETD9 | Q8NE22-2 | 0 | 0 | 0 | 0 | 0 |
| SETDB1 | Q15047-3 | 0 | 0 | 0 | 0 | 0 |
| SF1 | Q15637-2 | 521775.65 | 294996.12 | 274131.88 | 373786.97 | 289176.53 |

| Gene | ID | s1_16 | s2_21 | s2_22 | s2_23 | s3_31 |
|---|---|---|---|---|---|---|
| SF1 | Q15637-5 | 87985.38 | 129650.88 | 107294.266 | 139978.61 | 144086.2 |
| SF1 | Q15637-6 | 87985.38 | 129650.88 | 107294.266 | 139978.61 | 144086.2 |
| SF3A1 | Q15459 | 723874.43 | 304010.53 | 468076.036 | 505298.7 | 396420.2 |
| SF3A2 | Q15428 | 186915.133 | 701688.75 | 481366.46 | 200292.06 | 0 |
| SF3A3 | Q12874 | 554498.308 | 254608.69 | 455734.51 | 372157.25 | 227093.437 |
| SF3B1 | O75533 | 332492.602 | 426644.15 | 364952.716 | 405721.7 | 257322.73 |
| SF3B2 | Q13435 | 593740.71 | 735783.67 | 496889.95 | 361734.37 | 299715.662 |
| SF3B3 | Q15393 | 561681.76 | 468990.8 | 597789.055 | 495288.64 | 326807.393 |
| SF3B4 | Q15427 | 289826.023 | 41217.137 | 213641.92 | 322211.09 | 279240.29 |
| SF3B5 | Q9BWJ5 | 0 | 0 | 0 | 0 | 0 |
| SF3B6 | Q9Y3B4 | 444319.54 | 201343.896 | 292706.31 | 137066.08 | 43097.836 |
| SFN | P31947 | 2505338.5 | 3909552.8 | 7551993.5 | 1948309.6 | 665225.5 |
| SFN | P31947-2 | 74665.6 | 0 | 0 | 0 | 0 |
| SFPQ | P23246 | 2586976.34 | 1513408.833 | 2482667.214 | 1302968.086 | 646601.168 |
| SFRP1 | Q8N474 | 0 | 0 | 0 | 0 | 0 |
| SFSWAP | Q12872-2 | 0 | 0 | 0 | 0 | 0 |
| SFT2D3 | Q587I9 | 0 | 0 | 0 | 0 | 0 |
| SFXN1 | Q9H9B4 | 0 | 0 | 191708.05 | 85509.484 | 70531.65 |
| SFXN3 | Q9BWM7 | 0 | 143122.48 | 94529.945 | 122795.468 | 71243.79 |
| SGCA | Q16586 | 0 | 0 | 0 | 0 | 0 |
| SGCA | Q16586-2 | 0 | 0 | 0 | 0 | 0 |
| SGCB | Q16585 | 0 | 0 | 73338.796 | 0 | 40422.4 |
| SGCD | Q92629-2 | 0 | 0 | 253763.39 | 0 | 32122.678 |
| SGCE | O43556-3 | 0 | 0 | 27137.05 | 0 | 0 |
| SGCG | Q13326 | 0 | 0 | 0 | 28499.293 | 0 |
| SGPL1 | O95470 | 39239.016 | 45761.973 | 137507.513 | 0 | 0 |
| SGSH | P51688 | 0 | 0 | 0 | 0 | 0 |
| SGTA | O43765 | 535963.4 | 296570.06 | 484169.97 | 269120.06 | 0 |
| SGTB | Q96EQ0 | 0 | 0 | 0 | 0 | 0 |
| SH2D4A | Q9H788-2 | 0 | 0 | 0 | 0 | 0 |
| SH3BGR | P55822 | 0 | 0 | 0 | 0 | 83250.18 |
| SH3BGRL | O75368 | 1082096.43 | 333457.47 | 1107074.8 | 432573.53 | 387330.28 |
| SH3BGRL2 | Q9UJC5 | 0 | 0 | 0 | 0 | 0 |
| SH3BGRL3 | Q9H299 | 81650.71 | 368783.2 | 549135.9 | 0 | 0 |
| SH3BP1 | Q9Y3L3-2 | 173646.86 | 0 | 160371.6 | 82122 | 0 |
| SH3BP5L | Q7L8J4 | 0 | 0 | 0 | 0 | 0 |
| SH3GL1 | Q99961 | 239478.676 | 336512.78 | 402801.72 | 241990.69 | 0 |
| SH3GLB1 | Q9Y371-2 | 263245.06 | 38976.098 | 492836.56 | 469553.405 | 399988.54 |
| SH3GLB1 | Q9Y371-3 | 0 | 0 | 0 | 0 | 0 |
| SH3GLB2 | Q9NR46-2 | 9811.075 | 0 | 96294.68 | 0 | 130336.284 |
| SH3KBP1 | Q96B97-2 | 91752.78 | 0 | 142770.6 | 167550.98 | 0 |
| SH3PXD2A | Q5TCZ1-3 | 0 | 0 | 0 | 0 | 0 |
| SH3PXD2B | A1X283 | 82743.98 | 148460.3 | 180035.56 | 107286.55 | 0 |

| Gene | ID | s1_16 | s2_21 | s2_22 | s2_23 | s3_31 |
|---|---|---|---|---|---|---|
| SHANK2 | Q9UPX8-3 | 0 | 0 | 0 | 0 | 0 |
| SHC1 | P29353-2 | 0 | 0 | 0 | 0 | 0 |
| SHC1 | P29353-6 | 31538.854 | 0 | 0 | 0 | 0 |
| SHISA4 | Q96DD7 | 0 | 0 | 0 | 0 | 0 |
| SHMT1 | P34896-2 | 441493.44 | 145656.5 | 246099.16 | 192841 | 0 |
| SHMT2 | P34897-3 | 490054.52 | 251792.4 | 279007.72 | 328271.565 | 150762.86 |
| SHMT2 | P34897-2 | 0 | 0 | 0 | 0 | 0 |
| SHOC2 | Q9UQ13 | 0 | 0 | 0 | 0 | 0 |
| SHOX | O15266-2 | 0 | 0 | 0 | 0 | 0 |
| SHOX2 | O60902-2 | 0 | 0 | 0 | 0 | 0 |
| SHPK | Q9UHJ6 | 0 | 0 | 0 | 0 | 0 |
| SHROOM3 | Q8TF72 | 0 | 0 | 0 | 0 | 0 |
| SIGMAR1 | Q99720 | 0 | 28823.924 | 40970.26 | 29801.436 | 28964.182 |
| SIK2 | Q9H0K1 | 0 | 0 | 0 | 0 | 0 |
| SIK3 | Q9Y2K2-7 | 0 | 0 | 0 | 0 | 0 |
| SIN3A | Q96ST3 | 121476.984 | 0 | 100086.704 | 10305.902 | 33711.746 |
| SIPA1 | Q96FS4 | 0 | 0 | 0 | 0 | 0 |
| SIPA1L2 | Q9P2F8 | 0 | 0 | 0 | 0 | 0 |
| SIRPA | P78324-4 | 0 | 0 | 0 | 0 | 0 |
| SIRT1 | Q96EB6-2 | 0 | 0 | 0 | 0 | 0 |
| SIRT2 | Q8IXJ6-2 | 0 | 0 | 85417.2 | 147173.6 | 153393.69 |
| SIRT3 | Q9NTG7 | 0 | 0 | 0 | 0 | 0 |
| SIRT5 | Q9NXA8-2 | 0 | 0 | 125967.32 | 0 | 0 |
| SIX1 | Q15475 | 0 | 0 | 0 | 0 | 0 |
| SIX4 | Q9UIU6 | 0 | 0 | 0 | 0 | 0 |
| SKI | P12755 | 0 | 0 | 0 | 0 | 0 |
| SKIV2L | Q15477 | 0 | 0 | 96090.01 | 134763.33 | 0 |
| SKP1 | P63208 | 1803025.25 | 5129606.5 | 590563.44 | 523237.9 | 399359.28 |
| SKP1 | P63208-2 | 0 | 0 | 0 | 0 | 0 |
| SLAIN2 | Q9P270 | 0 | 0 | 52584.453 | 0 | 0 |
| SLC12A2 | P55011-3 | 0 | 0 | 0 | 0 | 0 |
| SLC12A7 | Q9Y666 | 0 | 0 | 0 | 0 | 0 |
| SLC12A9 | Q9BXP2 | 0 | 0 | 0 | 0 | 0 |
| SLC16A1 | P53985 | 0 | 0 | 0 | 0 | 0 |
| SLC16A3 | O15427 | 0 | 0 | 0 | 0 | 0 |
| SLC1A4 | P43007-2 | 0 | 0 | 0 | 0 | 0 |
| SLC1A5 | Q15758-2 | 0 | 0 | 0 | 0 | 0 |
| SLC22A3 | O75751 | 0 | 0 | 0 | 0 | 0 |
| SLC25A1 | P53007 | 0 | 134399.06 | 121610.12 | 0 | 0 |
| SLC25A10 | Q9UBX3-2 | 0 | 0 | 0 | 0 | 0 |
| SLC25A11 | Q02978 | 153854.22 | 132163.631 | 290175.616 | 165187.743 | 163115.144 |
| SLC25A12 | O75746 | 0 | 87419.05 | 118755.995 | 112677.737 | 112140.718 |
| SLC25A13 | Q9UJS0-2 | 157329.42 | 53012.883 | 172203.816 | 63784.6885 | 55888.94 |

| Gene | ID | s1_16 | s2_21 | s2_22 | s2_23 | s3_31 |
|---|---|---|---|---|---|---|
| SLC25A20 | O43772 | 0 | 0 | 0 | 0 | 0 |
| SLC25A22 | Q9H936 | 0 | 0 | 0 | 0 | 46307.938 |
| SLC25A24 | Q6NUK1 | 310927.722 | 131656.05 | 241703.21 | 108147.49 | 103722.86 |
| SLC25A25 | Q6KCM7-2 | 0 | 0 | 0 | 0 | 0 |
| SLC25A3 | Q00325-2 | 0 | 342739.328 | 519236.69 | 172499.19 | 65283.453 |
| SLC25A3 | Q00325 | 0 | 54077.477 | 66254.63 | 58463.363 | 64998.562 |
| SLC25A4 | P12235 | 645618.64 | 580351.74 | 1054900.664 | 1430616.87 | 1085985.94 |
| SLC25A42 | Q86VD7 | 0 | 0 | 0 | 0 | 0 |
| SLC25A46 | Q96AG3 | 0 | 0 | 24446.514 | 0 | 0 |
| SLC25A5 | P05141 | 648379.09 | 563656.99 | 1065179.58 | 1413007.33 | 1082823.99 |
| SLC25A6 | P12236 | 662841.79 | 616538.604 | 1097797.724 | 1438504.51 | 1081769.93 |
| SLC26A2 | P50443 | 0 | 0 | 0 | 0 | 0 |
| SLC27A1 | Q6PCB7 | 0 | 27532.398 | 38383.71 | 0 | 27060.668 |
| SLC27A3 | Q5K4L6-2 | 0 | 0 | 0 | 0 | 0 |
| SLC27A3 | Q5K4L6 | 0 | 0 | 0 | 0 | 0 |
| SLC27A4 | Q6P1M0-2 | 0 | 0 | 64241.49 | 0 | 0 |
| SLC27A5 | Q9Y2P5-2 | 0 | 0 | 0 | 0 | 0 |
| SLC29A4 | Q7RTT9-2 | 0 | 0 | 0 | 0 | 0 |
| SLC2A1 | P11166 | 0 | 0 | 346158.56 | 0 | 0 |
| SLC2A4 | P14672 | 0 | 0 | 0 | 0 | 0 |
| SLC2A5 | P22732 | 0 | 0 | 0 | 0 | 0 |
| SLC30A5 | Q8TAD4-3 | 0 | 0 | 0 | 0 | 0 |
| SLC30A6 | Q6NXT4-2 | 0 | 0 | 27038.9 | 0 | 0 |
| SLC30A7 | Q8NEW0 | 0 | 0 | 0 | 0 | 0 |
| SLC30A9 | Q6PML9 | 0 | 0 | 0 | 0 | 0 |
| SLC35B1 | P78383-2 | 0 | 0 | 0 | 0 | 0 |
| SLC35B4 | Q969S0-2 | 0 | 0 | 0 | 0 | 0 |
| SLC35E1 | Q96K37 | 0 | 0 | 0 | 0 | 0 |
| SLC37A4 | O43826-2 | 0 | 0 | 0 | 0 | 0 |
| SLC38A10 | Q9HBR0 | 0 | 0 | 0 | 0 | 0 |
| SLC38A2 | Q96QD8-2 | 0 | 0 | 0 | 0 | 0 |
| SLC39A14 | Q15043-2 | 0 | 22051.822 | 38535.6 | 18962.16 | 0 |
| SLC39A6 | Q13433-2 | 0 | 0 | 0 | 0 | 0 |
| SLC39A7 | Q92504 | 0 | 0 | 0 | 0 | 0 |
| SLC3A2 | P08195-3 | 0 | 0 | 0 | 0 | 0 |
| SLC3A2 | P08195-2 | 0 | 0 | 26672.496 | 0 | 0 |
| SLC41A3 | Q96GZ6-2 | 0 | 20174.467 | 28462.008 | 0 | 0 |
| SLC44A1 | Q8WWI5-2 | 0 | 21466.422 | 28461.133 | 0 | 0 |
| SLC44A2 | Q8IWA5-3 | 214322.38 | 430538.53 | 283681.16 | 185829.61 | 161430.62 |
| SLC44A2 | Q8IWA5-2 | 0 | 32559.773 | 49299.01 | 22231.395 | 29256.324 |
| SLC4A1 | P02730 | 0 | 79069.41 | 423695.41 | 340602.97 | 913099.928 |
| SLC4A1AP | Q9BWU0 | 0 | 0 | 0 | 0 | 0 |
| SLC4A3 | P48751-2 | 0 | 0 | 0 | 0 | 0 |

| Gene | ID | s1_16 | s2_21 | s2_22 | s2_23 | s3_31 |
|---|---|---|---|---|---|---|
| SLC4A7 | Q9Y6M7-12 | 0 | 0 | 0 | 0 | 0 |
| SLC66A3 | Q8N755 | 0 | 0 | 0 | 0 | 0 |
| SLC6A20 | Q9NP91-2 | 0 | 0 | 0 | 0 | 0 |
| SLC7A2 | P52569-2 | 0 | 0 | 0 | 0 | 0 |
| SLC9A3R1 | O14745 | 0 | 0 | 0 | 0 | 0 |
| SLC9A3R2 | Q15599-2 | 0 | 0 | 0 | 0 | 0 |
| SLIRP | Q9GZT3-2 | 0 | 0 | 0 | 0 | 0 |
| SLIT2 | O94813-2 | 0 | 0 | 0 | 0 | 0 |
| SLIT3 | O75094-2 | 0 | 0 | 0 | 0 | 0 |
| SLK | Q9H2G2-2 | 163969.58 | 0 | 174986.16 | 169736.73 | 107861.53 |
| SLMAP | Q14BN4-2 | 0 | 0 | 31036.793 | 0 | 0 |
| SLTM | Q9NWH9 | 221952.08 | 185116.83 | 216076.27 | 32707.38 | 32852.383 |
| SLU7 | O95391 | 0 | 0 | 0 | 0 | 0 |
| SMAD1 | Q15797 | 193985.97 | 0 | 496280.38 | 0 | 0 |
| SMAD2 | Q15796-2 | 0 | 0 | 357037.88 | 0 | 0 |
| SMAD3 | P84022 | 197721.16 | 0 | 484133.6 | 0 | 0 |
| SMAD4 | Q13485 | 66119.52 | 59882.867 | 143287.98 | 0 | 0 |
| SMAP | O00193 | 0 | 412960.97 | 363385.06 | 0 | 0 |
| SMAP1 | Q8IYB5-2 | 0 | 0 | 0 | 0 | 0 |
| SMARCA1 | P28370 | 0 | 90199.5 | 153216.94 | 79472.54 | 0 |
| SMARCA1 | P28370-2 | 0 | 0 | 0 | 0 | 0 |
| SMARCA2 | P51531-2 | 197938.935 | 215253.03 | 128114.13 | 149628.47 | 0 |
| SMARCA4 | P51532-2 | 309480.989 | 210699.56 | 125403.734 | 141781.27 | 0 |
| SMARCA5 | O60264 | 106758.836 | 109801.34 | 172097.22 | 0 | 0 |
| SMARCAD1 | Q9H4L7-2 | 0 | 0 | 0 | 0 | 0 |
| SMARCB1 | Q12824-2 | 314899.856 | 0 | 199690.92 | 0 | 0 |
| SMARCC1 | Q92922 | 1171509.145 | 232005.733 | 640746 | 518599.01 | 391043.09 |
| SMARCC2 | Q8TAQ2-2 | 364089.514 | 126503.04 | 445082.97 | 263031.72 | 154518.23 |
| SMARCC2 | Q8TAQ2 | 137921.81 | 70163.48 | 0 | 58811.914 | 66372.26 |
| SMARCD1 | Q96GM5-2 | 264605.92 | 0 | 216474.7 | 237020.53 | 160139.4 |
| SMARCD2 | Q92925 | 216856.52 | 0 | 216474.7 | 237020.53 | 160139.4 |
| SMARCD2 | Q92925-2 | 44724.62 | 0 | 0 | 0 | 0 |
| SMARCD3 | Q6STE5-2 | 216856.52 | 0 | 216474.7 | 237020.53 | 160139.4 |
| SMARCD3 | Q6STE5 | 44552.812 | 0 | 0 | 0 | 0 |
| SMARCE1 | Q969G3-2 | 857597.307 | 0 | 220410.77 | 263482.7 | 180217.19 |
| SMARCE1 | Q969G3-3 | 79189.66 | 0 | 0 | 67569.234 | 59078.355 |
| SMC1A | Q14683 | 391894.24 | 581678.346 | 329932.93 | 300228.32 | 169184.13 |
| SMC2 | O95347-2 | 196428.58 | 0 | 90405.984 | 132997.66 | 72148.46 |
| SMC3 | Q9UQE7 | 398593.407 | 253060.618 | 322315.17 | 212823.38 | 149491.47 |
| SMC4 | Q9NTJ3 | 112977.35 | 0 | 121960.766 | 0 | 0 |
| SMC4 | Q9NTJ3-2 | 54110.207 | 0 | 0 | 0 | 0 |
| SMC6 | Q96SB8-2 | 0 | 0 | 0 | 0 | 0 |
| SMCHD1 | A6NHR9 | 129542.805 | 0 | 60291.363 | 129613 | 0 |

| Gene | ID | s1_16 | s2_21 | s2_22 | s2_23 | s3_31 |
| --- | --- | --- | --- | --- | --- | --- |
| SMCHD1 | A6NHR9-2 | 0 | 0 | 0 | 0 | 0 |
| SMDT1 | Q9H4I9 | 0 | 0 | 0 | 0 | 0 |
| SMIM20 | Q8N5G0-2 | 0 | 0 | 0 | 0 | 0 |
| SMN1 | Q16637-2 | 0 | 0 | 0 | 0 | 0 |
| SMNDC1 | O75940 | 320821.3 | 0 | 152207.1 | 0 | 0 |
| SMPD4 | Q9NXE4-4 | 0 | 35372.625 | 47764.125 | 32119.018 | 0 |
| SMPX | Q9UHP9 | 0 | 0 | 0 | 0 | 0 |
| SMS | P52788 | 306231.53 | 0 | 223172.1 | 296926.44 | 269348.1 |
| SMS | P52788-2 | 0 | 0 | 0 | 0 | 0 |
| SMTN | P53814-5 | 0 | 0 | 0 | 160534.15 | 62067.305 |
| SMTN | P53814-2 | 0 | 0 | 0 | 0 | 0 |
| SMTNL1 | A8MU46 | 0 | 0 | 158428.14 | 158458.53 | 68222.8 |
| SMTNL2 | Q2TAL5 | 0 | 0 | 0 | 0 | 0 |
| SMU1 | Q2TAY7 | 727009.06 | 185693.17 | 417611.25 | 309813.25 | 175776.73 |
| SMU1 | Q2TAY7-2 | 0 | 0 | 0 | 0 | 0 |
| SMYD1 | Q8NB12 | 0 | 0 | 112450.914 | 252172.31 | 214684.66 |
| SMYD3 | Q9H7B4-3 | 0 | 0 | 0 | 0 | 0 |
| SMYD5 | Q6GMV2 | 0 | 0 | 0 | 0 | 0 |
| SNAP23 | O00161 | 147828.4 | 0 | 76887.375 | 150672.17 | 92808.1 |
| SNAP23 | O00161-2 | 0 | 0 | 0 | 0 | 0 |
| SNAP25 | P60880 | 0 | 0 | 0 | 0 | 0 |
| SNAP29 | O95721 | 0 | 0 | 0 | 0 | 0 |
| SNAP47 | Q5SQN1-4 | 0 | 0 | 0 | 0 | 0 |
| SNAPIN | O95295 | 0 | 0 | 98530.13 | 27310.469 | 0 |
| SNCA | P37840 | 0 | 0 | 160117.61 | 129232.97 | 96547.87 |
| SNCG | O76070 | 0 | 259153.61 | 201911.58 | 182978.12 | 80202.02 |
| SND1 | Q7KZF4 | 1371475.39 | 1001757 | 1997022.1 | 1570779.4 | 923952.9 |
| SNF8 | Q96H20-2 | 0 | 0 | 94807.586 | 0 | 0 |
| SNIP1 | Q8TAD8 | 0 | 0 | 0 | 0 | 0 |
| SNRNP200 | O75643 | 645481.91 | 358460.488 | 433232.973 | 448814.882 | 272120.88 |
| SNRNP27 | Q8WVK2 | 0 | 0 | 0 | 0 | 0 |
| SNRNP40 | Q96DI7 | 614546.231 | 1003466.7 | 280005.47 | 258720.39 | 64447.414 |
| SNRNP48 | Q6IEG0 | 0 | 0 | 0 | 0 | 0 |
| SNRNP70 | P08621 | 31409.143 | 572424.2 | 294016.12 | 416640.99 | 169959.48 |
| SNRPA | P09012 | 719132.96 | 1153595 | 551592.06 | 288078.94 | 233157.69 |
| SNRPA1 | P09661 | 1556374.54 | 138976.55 | 767959 | 767459.2 | 511035.16 |
| SNRPB | P14678-2 | 975832.94 | 1086697.8 | 1049748.1 | 149812.95 | 0 |
| SNRPB2 | P08579 | 249526.3 | 322839.25 | 269453.75 | 165517.83 | 0 |
| SNRPC | P09234 | 0 | 270911.28 | 202645.34 | 0 | 0 |
| SNRPD1 | P62314 | 593104.856 | 785285.375 | 470245.216 | 272281.09 | 198254.61 |
| SNRPD2 | P62316 | 945382.02 | 363114.32 | 608563.73 | 378437.666 | 72734.04 |
| SNRPD3 | P62318-2 | 1224176.26 | 864273.49 | 1498596.92 | 650562.26 | 263528.83 |
| SNRPE | P62304 | 1168613.16 | 605941.6 | 1751319.8 | 400712.854 | 298307.835 |

| Gene | ID | s1_16 | s2_21 | s2_22 | s2_23 | s3_31 |
|---|---|---|---|---|---|---|
| SNRPF | P62306 | 0 | 774623.5 | 439647 | 0 | 0 |
| SNRPGP15 | A8MWD9 | 1152371.55 | 124956.57 | 818237.75 | 540911.72 | 113499.336 |
| SNTA1 | Q13424 | 0 | 0 | 0 | 0 | 0 |
| SNTB1 | Q13884 | 0 | 0 | 78235.234 | 169092.514 | 166686.278 |
| SNTB2 | Q13425 | 0 | 0 | 67048.23 | 127776.527 | 0 |
| SNU13 | P55769 | 0 | 722619.7 | 888434.2 | 124304.03 | 0 |
| SNW1 | Q13573 | 401680.884 | 0 | 206792.62 | 343268.74 | 254789.92 |
| SNX1 | Q13596-2 | 0 | 570681.8 | 344240.44 | 0 | 0 |
| SNX12 | Q9UMY4-1 | 0 | 0 | 135472.92 | 160469.66 | 145685.36 |
| SNX17 | Q15036-2 | 165609.02 | 0 | 161419.61 | 240514.7 | 164235.56 |
| SNX18 | Q96RF0-2 | 0 | 0 | 446443.12 | 0 | 0 |
| SNX2 | O60749 | 207296.02 | 336388.7 | 285787.53 | 100455.375 | 0 |
| SNX2 | O60749-2 | 0 | 0 | 0 | 0 | 0 |
| SNX27 | Q96L92-3 | 0 | 0 | 82293.7 | 0 | 0 |
| SNX3 | O60493 | 0 | 361238 | 289593.06 | 127632.945 | 65022.35 |
| SNX30 | Q5VWJ9 | 0 | 0 | 0 | 0 | 0 |
| SNX4 | O95219-2 | 0 | 0 | 0 | 0 | 0 |
| SNX5 | Q9Y5X3 | 0 | 162411.42 | 405725.4 | 0 | 129441.99 |
| SNX6 | Q9UNH7 | 495936.766 | 128728.45 | 298423.03 | 349624.36 | 268385.44 |
| SNX6 | Q9UNH7-2 | 0 | 0 | 0 | 0 | 0 |
| SNX8 | Q9Y5X2 | 0 | 0 | 0 | 0 | 0 |
| SNX9 | Q9Y5X1 | 4769.077 | 154213.02 | 167958.64 | 284135.09 | 220204.61 |
| SOAT1 | P35610-2 | 0 | 0 | 0 | 0 | 0 |
| SOD1 | P00441 | 586492.862 | 0 | 119210.9 | 177208.8 | 61440.523 |
| SOD2 | P04179 | 0 | 346646.44 | 403688.38 | 358005.62 | 167151.11 |
| SOD2 | P04179-3 | 0 | 0 | 0 | 0 | 0 |
| SOD3 | P08294 | 0 | 0 | 0 | 0 | 0 |
| SON | P18583-2 | 331401.49 | 136141.83 | 157132.06 | 144792.86 | 139070.19 |
| SORBS1 | Q9BX66-2 | 0 | 0 | 0 | 0 | 0 |
| SORBS1 | Q9BX66-10 | 36681.348 | 191703.02 | 145274.42 | 93712.914 | 93854.945 |
| SORBS1 | Q9BX66-11 | 37554.664 | 190475.14 | 144343.92 | 92819.7 | 90410.72 |
| SORBS1 | Q9BX66-6 | 67774.94 | 198880.11 | 150713.28 | 94797.664 | 89097.2 |
| SORBS2 | O94875-11 | 74454.53 | 107064.445 | 130967.06 | 0 | 0 |
| SORBS2 | O94875-10 | 74154.125 | 91020.37 | 126999.24 | 78323.945 | 62740.87 |
| SORBS3 | O60504-2 | 0 | 0 | 0 | 0 | 0 |
| SORBS3 | O60504 | 0 | 0 | 0 | 0 | 0 |
| SORCS2 | Q96PQ0 | 0 | 0 | 0 | 0 | 0 |
| SORD | Q00796 | 340093.89 | 469890.53 | 377618.72 | 225256.19 | 161720.08 |
| SORD | Q00796-2 | 0 | 0 | 0 | 0 | 0 |
| SORT1 | Q99523-2 | 0 | 0 | 0 | 0 | 0 |
| SOS2 | Q07890-2 | 0 | 0 | 0 | 0 | 0 |
| SOX5 | P35711-2 | 65646.68 | 0 | 54440.52 | 0 | 0 |
| SOX6 | P35712-2 | 0 | 0 | 0 | 0 | 0 |

| Gene | ID | s1_16 | s2_21 | s2_22 | s2_23 | s3_31 |
|---|---|---|---|---|---|---|
| SOX9 | P48436 | 0 | 0 | 0 | 0 | 0 |
| SP1 | P08047-3 | 0 | 0 | 133976.92 | 0 | 0 |
| SP2 | Q02086-2 | 0 | 0 | 0 | 0 | 0 |
| SP3 | Q02447-2 | 0 | 0 | 0 | 0 | 0 |
| SP3 | Q02447 | 0 | 0 | 0 | 0 | 0 |
| SP4 | Q02446 | 0 | 0 | 0 | 0 | 0 |
| SPAG7 | O75391 | 0 | 0 | 130365.914 | 0 | 181934.64 |
| SPAG9 | O60271 | 0 | 0 | 157591.34 | 142501.42 | 87464.12 |
| SPAG9 | O60271-4 | 0 | 0 | 0 | 0 | 0 |
| SPARC | P09486 | 0 | 0 | 448640.3 | 463142.12 | 165800.95 |
| SPART | Q8N0X7 | 78762.46 | 182849.94 | 415179.06 | 0 | 0 |
| SPAST | Q9UBP0-2 | 0 | 0 | 0 | 0 | 0 |
| SPATA5 | Q8NB90-2 | 0 | 0 | 0 | 0 | 0 |
| SPATA8 | Q6RVD6 | 0 | 0 | 0 | 0 | 0 |
| SPATS2 | Q86XZ4 | 0 | 0 | 0 | 0 | 0 |
| SPATS2L | Q9NUQ6-3 | 117434.41 | 1193530.4 | 297402 | 266019.33 | 178045.375 |
| SPC24 | Q8NBT2 | 0 | 0 | 0 | 105939.664 | 0 |
| SPC25 | Q9HBM1 | 0 | 0 | 60714.75 | 0 | 0 |
| SPCS1 | Q9Y6A9 | 0 | 0 | 0 | 0 | 0 |
| SPCS2 | Q15005 | 0 | 51714.11 | 158200.74 | 176592.925 | 43808.42 |
| SPCS3 | P61009 | 0 | 127356.31 | 127998.37 | 0 | 0 |
| SPECC1L | Q69YQ0-2 | 0 | 0 | 0 | 0 | 0 |
| SPEG | Q15772-1 | 0 | 0 | 0 | 0 | 102810.45 |
| SPG21 | Q9NZD8-2 | 0 | 0 | 0 | 0 | 0 |
| SPG7 | Q9UQ90-2 | 0 | 0 | 0 | 0 | 0 |
| SPHKAP | Q2M3C7-2 | 0 | 0 | 0 | 0 | 0 |
| SPIN1 | Q9Y657 | 730112.827 | 107702.984 | 199905.52 | 188845.42 | 109392.95 |
| SPIN3 | Q5JUX0 | 0 | 0 | 0 | 0 | 0 |
| SPINDOC | Q9BUA3 | 0 | 0 | 0 | 0 | 0 |
| SPNS1 | Q9H2V7-2 | 0 | 0 | 0 | 0 | 0 |
| SPP1 | P10451-4 | 0 | 416128.97 | 894025.1 | 0 | 0 |
| SPP1 | P10451-5 | 0 | 478731.5 | 777115.6 | 0 | 0 |
| SPR | P35270 | 0 | 0 | 0 | 0 | 0 |
| SPRYD4 | Q8WW59 | 0 | 0 | 115868.22 | 0 | 0 |
| SPTA1 | P02549-2 | 0 | 0 | 165907.034 | 194971.916 | 330025.89 |
| SPTAN1 | Q13813-2 | 958494.6 | 461556.5 | 1361836.9 | 1452945.2 | 1144450.2 |
| SPTAN1 | Q13813-3 | 1086266.195 | 646886.209 | 1529207.41 | 1670683.026 | 1319035.726 |
| SPTB | P11277-2 | 0 | 542869.74 | 255049.675 | 312991.23 | 373086.44 |
| SPTBN1 | Q01082 | 630275.633 | 748272.98 | 1293596.84 | 1159439.78 | 1109213.57 |
| SPTBN2 | O15020-2 | 215859.33 | 213862.01 | 437109.5 | 358397.683 | 371640.648 |
| SPTLC1 | O15269 | 192482.67 | 37406.85 | 235422.49 | 201972.225 | 143074.594 |
| SPTLC2 | O15270 | 264484 | 0 | 0 | 0 | 0 |
| SQOR | Q9Y6N5 | 0 | 0 | 0 | 0 | 0 |

| Gene | ID | s1_16 | s2_21 | s2_22 | s2_23 | s3_31 |
|---|---|---|---|---|---|---|
| SQSTM1 | Q13501 | 0 | 0 | 0 | 0 | 0 |
| SRC | P12931-2 | 208242.38 | 86429.51 | 116657.65 | 83470.52 | 0 |
| SREK1 | Q8WXA9-2 | 308725.58 | 0 | 119746.49 | 204270.73 | 135012.23 |
| SRGAP2 | O75044 | 0 | 0 | 78635.484 | 81976.73 | 91123 |
| SRGAP3 | O43295-2 | 0 | 0 | 0 | 0 | 0 |
| SRI | P30626-2 | 463877.16 | 711163.6 | 623195.8 | 234796.86 | 0 |
| SRL | Q86TD4 | 0 | 310879.34 | 765146.4 | 902306.217 | 1037740.3 |
| SRM | P19623 | 532969.7 | 929873.44 | 485692.44 | 563059.7 | 308127.16 |
| SRP14 | P37108 | 13744298.9 | 1478102.7 | 3952442.5 | 3317737 | 1932010 |
| SRP19 | P09132 | 219642.61 | 0 | 180407.58 | 246108.38 | 208070.84 |
| SRP54 | P61011 | 225125.05 | 252024.3 | 137763.75 | 272535.94 | 201517.61 |
| SRP68 | Q9UHB9-4 | 242014.973 | 411044.44 | 413631.97 | 422767.38 | 471331.22 |
| SRP68 | Q9UHB9-2 | 0 | 0 | 0 | 0 | 0 |
| SRP72 | O76094 | 611760.2 | 242441.03 | 154705.42 | 156572.12 | 112910.305 |
| SRP9 | P49458 | 0 | 989330.4 | 891313.6 | 0 | 0 |
| SRPK1 | Q96SB4-3 | 0 | 0 | 0 | 0 | 0 |
| SRPK2 | P78362-2 | 0 | 0 | 0 | 0 | 0 |
| SRPRA | P08240-2 | 0 | 0 | 88353.8 | 105521.195 | 0 |
| SRPRB | Q9Y5M8 | 110973.27 | 177939.173 | 177426.01 | 0 | 0 |
| SRPX | P78539-2 | 0 | 0 | 0 | 0 | 0 |
| SRPX2 | O60687 | 0 | 0 | 0 | 82119.33 | 0 |
| SRR | Q9GZT4 | 153855.23 | 0 | 179849.22 | 0 | 231855.56 |
| SRRM1 | Q8IYB3-2 | 282544.022 | 342670.28 | 590415.1 | 465937.28 | 429504.38 |
| SRRM2 | Q9UQ35 | 220472.804 | 254892.367 | 332108.4 | 175389.2 | 0 |
| SRRT | Q9BXP5-2 | 527135.07 | 399797.75 | 359354.62 | 397333.16 | 211544.06 |
| SRSF1 | Q07955 | 2682626.3 | 734192.94 | 3155370.2 | 637709.56 | 0 |
| SRSF10 | O75494-2 | 463775.5 | 231808.78 | 721632.8 | 582328.7 | 0 |
| SRSF11 | Q05519-2 | 709760.92 | 177650.48 | 572473.5 | 299146.84 | 120483.39 |
| SRSF12 | Q8WXF0 | 323182.6 | 0 | 0 | 0 | 0 |
| SRSF2 | Q01130-2 | 702126.3 | 1589488.2 | 2471120.8 | 356978.2 | 0 |
| SRSF3 | P84103-2 | 2825084.4 | 1854096.47 | 4007712.8 | 1607847.61 | 688621.77 |
| SRSF4 | Q08170 | 0 | 2068127.8 | 982270.6 | 195979.5 | 0 |
| SRSF5 | Q13243 | 164342.48 | 436591.9 | 435459.7 | 412487.22 | 252640.39 |
| SRSF6 | Q13247-3 | 726191.25 | 2545947.5 | 1132196.2 | 143351.86 | 0 |
| SRSF7 | Q16629-2 | 2650358.46 | 1862686.045 | 3791224 | 1625077.33 | 770086.27 |
| SRSF9 | Q13242 | 369779.2 | 440606.12 | 536090.1 | 0 | 0 |
| SS18 | Q15532-2 | 0 | 0 | 0 | 0 | 0 |
| SSB | P05455 | 2824634.412 | 826752.25 | 1925015 | 1310202.5 | 789556.9 |
| SSBP1 | Q04837 | 1497996.94 | 171348.47 | 563550.2 | 745328.6 | 697243.44 |
| SSBP2 | P81877-2 | 0 | 0 | 0 | 0 | 0 |
| SSBP2 | P81877-4 | 0 | 0 | 0 | 0 | 0 |
| SSBP3 | Q9BWW4-2 | 0 | 0 | 0 | 0 | 0 |
| SSC5D | A1L4H1 | 0 | 0 | 0 | 0 | 3343027 |

| Gene | ID | s1_16 | s2_21 | s2_22 | s2_23 | s3_31 |
|---|---|---|---|---|---|---|
| SSPN | Q14714-3 | 0 | 0 | 0 | 0 | 0 |
| SSR1 | P43307 | 519919.295 | 79772.864 | 410628.58 | 464005.08 | 642785.301 |
| SSR3 | Q9UNL2-2 | 0 | 40726.47 | 218954.7 | 0 | 0 |
| SSR4 | P51571 | 0 | 1504459.92 | 756052.69 | 579059.32 | 303983.33 |
| SSRP1 | Q08945 | 781374.432 | 300298.38 | 473434.8 | 582429.06 | 430375.2 |
| SSU72 | Q9NP77 | 0 | 0 | 0 | 0 | 0 |
| ST13 | P50502 | 513463.55 | 1382144.6 | 453656.47 | 269907.66 | 131367.3 |
| STAB1 | Q9NY15 | 0 | 0 | 0 | 0 | 0 |
| STAC3 | Q96MF2-2 | 0 | 0 | 0 | 0 | 0 |
| STAC3 | Q96MF2 | 0 | 0 | 0 | 0 | 0 |
| STAG1 | Q8WVM7-2 | 125844.18 | 0 | 130308.7 | 0 | 0 |
| STAG2 | Q8N3U4-2 | 0 | 0 | 102831.43 | 0 | 0 |
| STAM | Q92783-2 | 46930.22 | 64198.66 | 151983.99 | 75249.56 | 60560.305 |
| STAM2 | O75886 | 0 | 0 | 0 | 0 | 0 |
| STAMBP | O95630 | 0 | 0 | 0 | 0 | 0 |
| STARD3 | Q14849-2 | 0 | 0 | 0 | 0 | 0 |
| STARD7 | Q9NQZ5 | 0 | 0 | 0 | 0 | 0 |
| STAT1 | P42224 | 0 | 344513.06 | 197190.1 | 66414.95 | 0 |
| STAT3 | P40763-2 | 0 | 36490.93 | 153571.948 | 231874.075 | 160974.69 |
| STAT5A | P42229-2 | 0 | 0 | 0 | 0 | 0 |
| STAT6 | P42226 | 0 | 0 | 0 | 0 | 0 |
| STATH | P02808 | 0 | 2170253.2 | 0 | 0 | 0 |
| STAU1 | O95793-2 | 161132.482 | 122471.78 | 128171.516 | 0 | 0 |
| STAU2 | Q9NUL3-2 | 0 | 0 | 0 | 0 | 0 |
| STBD1 | O95210 | 0 | 0 | 0 | 0 | 0 |
| STEAP3 | Q658P3-2 | 0 | 0 | 0 | 0 | 0 |
| STEAP4 | Q687X5-2 | 0 | 0 | 0 | 0 | 0 |
| STIM1 | Q13586-2 | 0 | 0 | 0 | 0 | 0 |
| STIM2 | Q9P246-2 | 0 | 0 | 0 | 0 | 44525.797 |
| STING1 | Q86WV6 | 0 | 31091.455 | 45527.754 | 38727.812 | 0 |
| STIP1 | P31948-2 | 2383920.01 | 1092524.9 | 1854715.6 | 1560798.2 | 1526371.5 |
| STK10 | O94804 | 0 | 0 | 0 | 0 | 0 |
| STK11IP | Q8N1F8 | 0 | 0 | 0 | 0 | 0 |
| STK24 | Q9Y6E0-2 | 419535.84 | 561680.1 | 592163.9 | 0 | 0 |
| STK25 | O00506 | 448930.34 | 1199361.8 | 772887.4 | 276195.78 | 0 |
| STK25 | O00506-2 | 0 | 0 | 0 | 0 | 0 |
| STK26 | Q9P289 | 653385.33 | 941202.7 | 507010.22 | 307564.03 | 149134.47 |
| STK3 | Q13188-2 | 158091.3 | 0 | 86687.875 | 0 | 0 |
| STK38 | Q15208 | 0 | 0 | 0 | 0 | 0 |
| STK38L | Q9Y2H1 | 0 | 0 | 0 | 0 | 0 |
| STK39 | Q9UEW8-2 | 0 | 93396.28 | 65599.16 | 133666.02 | 70751.766 |
| STK4 | Q13043-2 | 0 | 0 | 118963.64 | 0 | 0 |
| STMN1 | P16949-2 | 1837527.1 | 601254.6 | 539153.7 | 0 | 0 |

| Gene | ID | s1_16 | s2_21 | s2_22 | s2_23 | s3_31 |
|---|---|---|---|---|---|---|
| STOM | P27105 | 0 | 327163.503 | 299383.9 | 167616.177 | 106571.789 |
| STOML2 | Q9UJZ1-2 | 339403.56 | 0 | 115537.92 | 0 | 104228.51 |
| STOML2 | Q9UJZ1 | 46804.664 | 86782.055 | 105116.99 | 121096.77 | 90547.805 |
| STON1 | Q9Y6Q2-2 | 0 | 0 | 0 | 0 | 0 |
| STRAP | Q9Y3F4-2 | 699834.09 | 421246.4 | 487728.28 | 459999.56 | 200798.963 |
| STRBP | Q96SI9-2 | 478208.5 | 863952.3 | 493213.62 | 541300.2 | 181271.89 |
| STRIP1 | Q5VSL9-2 | 0 | 0 | 458152.4 | 48349.414 | 55088.65 |
| STRIP1 | Q5VSL9 | 0 | 0 | 19555.293 | 0 | 0 |
| STRN | O43815 | 0 | 0 | 154577.59 | 43889.492 | 69276.488 |
| STRN3 | Q13033-2 | 61644.902 | 43472.02 | 221702.72 | 157493.7 | 0 |
| STRN4 | Q9NRL3-3 | 87618.35 | 0 | 0 | 0 | 0 |
| STS | P08842 | 0 | 0 | 0 | 0 | 0 |
| STT3A | P46977 | 0 | 73278.44 | 240583.96 | 82732.38 | 63068.51 |
| STT3B | Q8TCJ2 | 0 | 8340.1875 | 33831.934 | 0 | 0 |
| STUB1 | Q9UNE7 | 102123.836 | 0 | 165242.97 | 0 | 0 |
| STX12 | Q86Y82 | 192317.78 | 34678.473 | 145981.12 | 203285.6 | 155849.39 |
| STX16 | O14662-2 | 0 | 0 | 0 | 0 | 0 |
| STX18 | Q9P2W9 | 0 | 33706.996 | 29962.1 | 31918.314 | 0 |
| STX2 | P32856-2 | 0 | 0 | 0 | 0 | 0 |
| STX4 | Q12846-2 | 0 | 0 | 0 | 0 | 0 |
| STX5 | Q13190-2 | 0 | 60069.277 | 60687.027 | 42826.383 | 0 |
| STX7 | O15400-2 | 0 | 410471.893 | 313527.517 | 378103.082 | 329647.11 |
| STX8 | Q9UNK0 | 0 | 0 | 32049.988 | 28226.35 | 0 |
| STXBP1 | P61764-2 | 80847.83 | 0 | 107656.09 | 223290.75 | 149204.2 |
| STXBP3 | O00186 | 0 | 0 | 71623.91 | 0 | 0 |
| STYX | Q8WUJ0 | 0 | 0 | 0 | 0 | 0 |
| SUB1 | P53999 | 0 | 1982797.6 | 1252695.2 | 0 | 0 |
| SUCLA2 | Q9P2R7-2 | 154617.56 | 575577.56 | 271522.94 | 161879.17 | 120645.85 |
| SUCLG1 | P53597 | 492532.07 | 596035.8 | 281656 | 292422.53 | 301967.25 |
| SUCLG2 | Q96I99 | 257156.1 | 216314.31 | 278065.88 | 191347.75 | 112640.414 |
| SUDS3 | Q9H7L9 | 0 | 0 | 0 | 0 | 0 |
| SUFU | Q9UMX1 | 0 | 0 | 0 | 0 | 0 |
| SUGP2 | Q8IX01-3 | 0 | 0 | 0 | 0 | 0 |
| SUGP2 | Q8IX01 | 64736.242 | 77931.65 | 46607.07 | 63524.652 | 61959.312 |
| SUGP2 | Q8IX01-4 | 0 | 0 | 0 | 0 | 0 |
| SUGT1 | Q9Y2Z0-2 | 230874.61 | 324581.9 | 245337.77 | 147852.61 | 0 |
| SULF1 | Q8IWU6 | 0 | 0 | 0 | 0 | 0 |
| SULF2 | Q8IWU5-2 | 0 | 0 | 0 | 0 | 0 |
| SULT1A1 | P50225 | 0 | 0 | 0 | 0 | 70955.96 |
| SULT1B1 | O43704 | 0 | 0 | 0 | 0 | 0 |
| SULT1E1 | P49888 | 0 | 175622.83 | 92116.55 | 137044.34 | 292646.3 |
| SULT2B1 | O00204-2 | 0 | 0 | 0 | 0 | 0 |
| SUMF2 | Q8NBJ7-2 | 0 | 0 | 0 | 0 | 0 |

| Gene | ID | s1_16 | s2_21 | s2_22 | s2_23 | s3_31 |
|---|---|---|---|---|---|---|
| SUMO1 | P63165 | 0 | 402461.1 | 360214.38 | 14204.182 | 0 |
| SUMO3 | P55854-2 | 0 | 0 | 0 | 0 | 0 |
| SUN1 | O94901-5 | 0 | 0 | 0 | 0 | 0 |
| SUN1 | O94901-8 | 0 | 54328.61 | 58360.34 | 62028.97 | 61091.516 |
| SUN2 | Q9UH99-2 | 0 | 0 | 45467.098 | 0 | 0 |
| SUN2 | Q9UH99 | 45586.203 | 89331.92 | 101466.01 | 74814.73 | 57451.887 |
| SUOX | P51687 | 0 | 0 | 68996.52 | 0 | 0 |
| SUPT16H | Q9Y5B9 | 399421.66 | 553748.5 | 317613.5 | 373672.1 | 239862.39 |
| SUPT4H1 | P63272 | 0 | 0 | 0 | 0 | 0 |
| SUPT5H | O00267 | 301775.894 | 194411.11 | 112694.86 | 189555.1 | 125467.53 |
| SUPT6H | Q7KZ85 | 161323.307 | 0 | 136971.2 | 209362.88 | 113373.82 |
| SUPV3L1 | Q8IYB8 | 0 | 0 | 0 | 0 | 0 |
| SURF1 | Q15526 | 0 | 0 | 0 | 0 | 0 |
| SURF4 | O15260-2 | 165171.62 | 234806.65 | 326841.47 | 336909.56 | 296225.745 |
| SUZ12 | Q15022 | 0 | 0 | 0 | 0 | 0 |
| SVEP1 | Q4LDE5 | 0 | 0 | 0 | 0 | 0 |
| SVIL | O95425-3 | 0 | 135198.27 | 169132.531 | 36221.965 | 0 |
| SVIL | O95425 | 56598.69 | 94304.71 | 93162.7 | 85003.79 | 89091.28 |
| SWAP70 | Q9UH65 | 0 | 0 | 40120.85 | 0 | 78975.266 |
| SYAP1 | Q96A49 | 0 | 0 | 0 | 0 | 0 |
| SYF2 | O95926-2 | 0 | 0 | 0 | 0 | 0 |
| SYMPK | Q92797 | 0 | 34468.527 | 111871.37 | 32109.955 | 0 |
| SYNC | Q9H7C4 | 0 | 0 | 0 | 0 | 0 |
| SYNCRIP | O60506 | 1081116.35 | 690587.3 | 1304031.2 | 832382.66 | 476330.09 |
| SYNCRIP | O60506-3 | 195888.14 | 0 | 0 | 0 | 0 |
| SYNE1 | Q8NF91 | 0 | 35383.215 | 55922.879 | 48000.05 | 43489.395 |
| SYNE2 | Q8WXH0-2 | 22389.514 | 45609.43 | 45682.984 | 42572.074 | 35974.52 |
| SYNE3 | Q6ZMZ3-2 | 0 | 0 | 0 | 0 | 0 |
| SYNJ2BP | P57105 | 0 | 85374.58 | 55510.992 | 96630.72 | 93119.45 |
| SYNM | O15061-2 | 150449.31 | 0 | 0 | 145557.28 | 263793.7 |
| SYNM | O15061 | 158482.36 | 0 | 0 | 150535.66 | 195031.36 |
| SYNPO | Q8N3V7 | 165281.154 | 111202.484 | 170525.2 | 72363.62 | 65730 |
| SYNPO | Q8N3V7-2 | 122802.016 | 0 | 133831.774 | 71947.95 | 65875.39 |
| SYNPO2 | Q9UMS6-5 | 0 | 0 | 57400.016 | 0 | 0 |
| SYNPO2 | Q9UMS6 | 0 | 110294.45 | 123548.49 | 104989.38 | 81814.83 |
| SYNPO2 | Q9UMS6-2 | 0 | 109380.86 | 122525.11 | 105039.64 | 80637.63 |
| SYNPO2L | Q9H987 | 0 | 112321.016 | 244280.943 | 141343.98 | 124595.39 |
| SYNPO2L | Q9H987-2 | 0 | 111116.055 | 191635.94 | 138656.9 | 134272.23 |
| SYNRG | Q9UMZ2-3 | 0 | 0 | 0 | 0 | 0 |
| SYNRG | Q9UMZ2-5 | 0 | 0 | 0 | 0 | 0 |
| SYPL1 | Q16563-2 | 0 | 0 | 120371.08 | 0 | 0 |
| SYPL1 | Q16563 | 0 | 0 | 0 | 0 | 0 |
| SYPL2 | Q5VXT5 | 0 | 0 | 0 | 0 | 0 |

| Gene | ID | s1_16 | s2_21 | s2_22 | s2_23 | s3_31 |
|---|---|---|---|---|---|---|
| SYPL2 | Q5VXT5-2 | 0 | 0 | 0 | 0 | 0 |
| SYT7 | O43581-3 | 0 | 0 | 0 | 0 | 0 |
| SYVN1 | Q86TM6-2 | 0 | 0 | 30770.107 | 0 | 0 |
| TAB1 | Q15750 | 174179.4 | 0 | 52599.9 | 0 | 0 |
| TAB1 | Q15750-2 | 0 | 0 | 0 | 0 | 0 |
| TAB2 | Q9NYJ8-2 | 63443.766 | 0 | 0 | 0 | 0 |
| TACC1 | O75410-2 | 0 | 0 | 0 | 0 | 0 |
| TACC2 | O95359-3 | 0 | 0 | 0 | 0 | 0 |
| TACC2 | O95359 | 0 | 0 | 0 | 0 | 0 |
| TACO1 | Q9BSH4 | 0 | 0 | 64124.547 | 0 | 0 |
| TACSTD2 | P09758 | 0 | 0 | 0 | 0 | 0 |
| TAF10 | Q12962 | 0 | 0 | 0 | 0 | 0 |
| TAF15 | Q92804-2 | 319617.8 | 5031176.5 | 1296082.2 | 421754.6 | 0 |
| TAF4 | O00268 | 0 | 0 | 0 | 0 | 0 |
| TAF5 | Q15542-2 | 0 | 0 | 0 | 0 | 0 |
| TAF6 | P49848-2 | 0 | 0 | 0 | 0 | 0 |
| TAF7 | Q15545 | 0 | 0 | 0 | 0 | 0 |
| TAF9 | Q16594 | 0 | 0 | 0 | 0 | 0 |
| TAGLN | Q01995 | 0 | 293993.5 | 227929.92 | 181946.69 | 0 |
| TAGLN2 | P37802-2 | 215328.223 | 261358.02 | 291231.66 | 363381.44 | 181556.62 |
| TALDO1 | P37837 | 657083.5 | 1055096.6 | 1035006 | 273034.06 | 0 |
| TANC2 | Q9HCD6-2 | 0 | 0 | 0 | 0 | 0 |
| TAOK1 | Q7L7X3-3 | 0 | 0 | 0 | 0 | 0 |
| TAP1 | Q03518 | 0 | 0 | 0 | 0 | 0 |
| TAPT1 | Q6NXT6-2 | 0 | 0 | 0 | 0 | 0 |
| TARDBP | Q13148 | 542197.29 | 468383.28 | 246135.12 | 389286.17 | 335941.7 |
| TARS1 | P26639 | 251534.25 | 142593.72 | 159737.98 | 323744.53 | 182131.03 |
| TARS2 | Q9BW92-2 | 0 | 0 | 0 | 0 | 0 |
| TARS3 | A2RTX5-2 | 0 | 0 | 97610.52 | 230361.3 | 142296.02 |
| TASOR | Q9UK61-3 | 0 | 0 | 0 | 0 | 0 |
| TASOR2 | Q5VWN6-2 | 0 | 0 | 0 | 0 | 0 |
| TATDN1 | Q6P1N9 | 244243.84 | 0 | 89245.34 | 0 | 0 |
| TATDN3 | Q17R31-2 | 0 | 0 | 0 | 0 | 0 |
| TAX1BP3 | O14907 | 134748.94 | 245625.66 | 383457.62 | 0 | 0 |
| TBC1D10B | Q4KMP7 | 0 | 0 | 0 | 0 | 0 |
| TBC1D13 | Q9NVG8 | 89482.28 | 0 | 136646.31 | 132984.1 | 0 |
| TBC1D15 | Q8TC07-2 | 0 | 0 | 101495.336 | 0 | 0 |
| TBC1D17 | Q9HA65-2 | 0 | 0 | 0 | 0 | 0 |
| TBC1D23 | Q9NUY8-2 | 0 | 0 | 43383.53 | 93616.055 | 0 |
| TBC1D24 | Q9ULP9-2 | 0 | 0 | 0 | 0 | 0 |
| TBC1D2B | Q9UPU7 | 0 | 0 | 0 | 0 | 0 |
| TBC1D31 | Q96DN5-2 | 0 | 0 | 0 | 0 | 0 |
| TBC1D4 | O60343-2 | 0 | 0 | 59031.74 | 0 | 0 |

| Gene | ID | s1_16 | s2_21 | s2_22 | s2_23 | s3_31 |
| --- | --- | --- | --- | --- | --- | --- |
| TBC1D9B | Q66K14-2 | 0 | 0 | 0 | 0 | 0 |
| TBCA | O75347 | 113979.082 | 185823.44 | 179984.88 | 0 | 0 |
| TBCB | Q99426 | 280474.49 | 599572.25 | 321604.28 | 215229.36 | 227794.61 |
| TBCC | Q15814 | 0 | 0 | 0 | 0 | 0 |
| TBCD | Q9BTW9-4 | 0 | 0 | 93972.74 | 0 | 90883.55 |
| TBCE | Q15813-2 | 66679.74 | 0 | 84900.555 | 143513.34 | 0 |
| TBCEL | Q5QJ74 | 0 | 0 | 0 | 0 | 92084.414 |
| TBL1X | O60907 | 266339.25 | 377366.7 | 369904.38 | 0 | 0 |
| TBL1X | O60907-2 | 379593.89 | 377366.7 | 369904.38 | 0 | 0 |
| TBL1XR1 | Q9BZK7 | 266127.477 | 435433.17 | 370314.89 | 68431.836 | 73534.5 |
| TBL1Y | Q9BQ87 | 0 | 0 | 0 | 0 | 0 |
| TBL2 | Q9Y4P3 | 0 | 39719.79 | 142647.441 | 201058.88 | 112323.65 |
| TBL3 | Q12788 | 0 | 0 | 106580.78 | 0 | 0 |
| TBP | P20226-2 | 0 | 0 | 59603.84 | 0 | 0 |
| TBPL1 | P62380 | 0 | 0 | 0 | 0 | 0 |
| TBRG4 | Q969Z0-2 | 0 | 0 | 0 | 0 | 0 |
| TBX15 | Q96SF7-2 | 0 | 0 | 0 | 0 | 0 |
| TBX15 | Q96SF7 | 0 | 0 | 0 | 0 | 0 |
| TBX18 | O95935 | 53396.71 | 0 | 0 | 0 | 0 |
| TBX21 | Q9UL17 | 0 | 0 | 0 | 0 | 0 |
| TBX3 | O15119-2 | 0 | 0 | 0 | 0 | 0 |
| TBX4 | P57082-2 | 0 | 0 | 0 | 0 | 0 |
| TCAF1 | Q9Y4C2-2 | 0 | 0 | 92801.32 | 189737.16 | 134277.31 |
| TCAP | O15273 | 0 | 0 | 0 | 0 | 44399.54 |
| TCEA1 | P23193 | 0 | 160609.14 | 169053.08 | 0 | 0 |
| TCEA2 | Q15560-2 | 0 | 0 | 0 | 0 | 0 |
| TCEA3 | O75764 | 0 | 0 | 0 | 0 | 0 |
| TCEAL3 | Q969E4 | 0 | 0 | 0 | 0 | 0 |
| TCEAL5 | Q5H9L2 | 0 | 0 | 0 | 0 | 0 |
| TCERG1 | O14776-2 | 57142.875 | 134102.66 | 249007.31 | 0 | 0 |
| TCF12 | Q99081-3 | 0 | 0 | 0 | 38878.953 | 0 |
| TCF12 | Q99081-2 | 0 | 0 | 0 | 0 | 0 |
| TCF20 | Q9UGU0-2 | 0 | 0 | 0 | 0 | 0 |
| TCF25 | Q9BQ70 | 0 | 0 | 0 | 0 | 0 |
| TCF3 | P15923-2 | 0 | 0 | 0 | 0 | 0 |
| TCF4 | P15884-12 | 0 | 0 | 0 | 0 | 0 |
| TCF4 | P15884-10 | 0 | 0 | 0 | 0 | 0 |
| TCF7L1 | Q9HCS4 | 0 | 0 | 0 | 0 | 0 |
| TCF7L2 | Q9NQB0-16 | 0 | 0 | 0 | 0 | 0 |
| TCOF1 | Q13428-2 | 0 | 350122.84 | 272752.94 | 0 | 0 |
| TCP1 | P17987 | 1953737.397 | 495009.054 | 1308192.206 | 1727228.21 | 1512768.29 |
| TCTN2 | Q96GX1-2 | 0 | 0 | 0 | 0 | 0 |
| TDP2 | O95551-2 | 0 | 0 | 0 | 0 | 0 |

| Gene | ID | s1_16 | s2_21 | s2_22 | s2_23 | s3_31 |
| --- | --- | --- | --- | --- | --- | --- |
| TDRD3 | Q9H7E2-2 | 0 | 0 | 0 | 0 | 0 |
| TEAD1 | P28347 | 0 | 0 | 31076.904 | 0 | 0 |
| TEAD2 | Q15562-2 | 0 | 0 | 0 | 0 | 0 |
| TEAD3 | Q99594 | 0 | 0 | 0 | 0 | 0 |
| TECR | Q9NZ01 | 0 | 0 | 56382.66 | 0 | 0 |
| TECRL | Q5HYJ1 | 0 | 0 | 0 | 0 | 0 |
| TELO2 | Q9Y4R8 | 0 | 0 | 0 | 0 | 0 |
| TENM3 | Q9P273 | 83503.15 | 0 | 0 | 19516.43 | 0 |
| TENM4 | Q6N022 | 0 | 0 | 0 | 0 | 0 |
| TERF2 | Q15554 | 0 | 0 | 0 | 0 | 0 |
| TERF2IP | Q9NYB0 | 237844.88 | 0 | 106389.89 | 182345.5 | 0 |
| TES | Q9UGI8 | 222955.77 | 444412.78 | 337375.06 | 0 | 0 |
| TES | Q9UGI8-2 | 64556.816 | 67492.06 | 0 | 0 | 0 |
| TEX10 | Q9NXF1-2 | 0 | 33727.12 | 131742.44 | 35668.477 | 69805.742 |
| TEX264 | Q9Y6I9 | 0 | 0 | 0 | 0 | 0 |
| TEX35 | Q5T0J7 | 0 | 0 | 0 | 0 | 0 |
| TF | P02787 | 326724.38 | 600390.5 | 784857.7 | 3438236.65 | 1084890.1 |
| TFAM | Q00059 | 0 | 0 | 0 | 0 | 0 |
| TFAP2A | P05549-5 | 0 | 0 | 0 | 0 | 0 |
| TFAP4 | Q01664 | 0 | 0 | 0 | 0 | 0 |
| TFCP2 | Q12800-4 | 130377.07 | 0 | 129277.484 | 138090.33 | 0 |
| TFCP2 | Q12800-2 | 29486.703 | 0 | 0 | 46406.36 | 55999.52 |
| TFDP1 | Q14186-2 | 0 | 0 | 0 | 0 | 0 |
| TFG | Q92734-2 | 649468.714 | 684599.78 | 449512.89 | 539397.46 | 268460.84 |
| TFRC | P02786 | 0 | 87387.871 | 161449.346 | 138800.38 | 88258.484 |
| TGFB1I1 | O43294 | 0 | 0 | 0 | 38234.863 | 25996.916 |
| TGFB2 | P61812-2 | 0 | 0 | 0 | 0 | 0 |
| TGFBI | Q15582 | 690279.75 | 610101.27 | 469026.63 | 797325.08 | 445079.975 |
| TGM1 | P22735 | 0 | 0 | 0 | 0 | 0 |
| TGM1 | P22735-2 | 0 | 0 | 0 | 0 | 0 |
| TGM2 | P21980 | 0 | 198731.37 | 240506.28 | 147728.602 | 269069.13 |
| TGM3 | Q08188 | 142768.374 | 0 | 0 | 0 | 0 |
| THAP11 | Q96EK4 | 0 | 0 | 0 | 0 | 0 |
| THAP4 | Q8WY91-2 | 0 | 0 | 0 | 0 | 0 |
| THBS1 | P07996 | 568142.416 | 988802.44 | 1529069.92 | 1358650.92 | 345623.97 |
| THBS2 | P35442 | 0 | 224946.92 | 116443.29 | 162527.67 | 0 |
| THBS3 | P49746 | 0 | 0 | 80070.47 | 232348.8 | 131035.73 |
| THBS4 | P35443 | 0 | 440803.11 | 336420.635 | 650336.204 | 336567.75 |
| THEM6 | Q8WUY1 | 0 | 0 | 0 | 0 | 0 |
| THG1L | Q9NWX6 | 0 | 0 | 0 | 0 | 0 |
| THNSL1 | Q8IYQ7 | 0 | 0 | 0 | 0 | 0 |
| THOC1 | Q96FV9 | 0 | 0 | 0 | 0 | 0 |
| THOC2 | Q8NI27 | 0 | 0 | 261750.6 | 0 | 90573.945 |

| Gene | ID | s1_16 | s2_21 | s2_22 | s2_23 | s3_31 |
|---|---|---|---|---|---|---|
| THOC3 | Q96J01 | 0 | 0 | 0 | 0 | 0 |
| THOC5 | Q13769 | 0 | 0 | 0 | 0 | 0 |
| THOC6 | Q86W42 | 155041.7 | 0 | 138822.72 | 107354.82 | 80203.05 |
| THOC6 | Q86W42-3 | 26155.102 | 0 | 0 | 0 | 0 |
| THOC7 | Q6I9Y2 | 0 | 0 | 0 | 0 | 0 |
| THOP1 | P52888 | 191818.28 | 0 | 142875.08 | 175346.02 | 111710.875 |
| THRAP3 | Q9Y2W1 | 115312.02 | 644231.4 | 205975.4 | 66325.336 | 0 |
| THSD4 | Q6ZMP0 | 0 | 0 | 0 | 0 | 0 |
| THSD4 | Q6ZMP0-4 | 68199.89 | 37226.8 | 54935.094 | 0 | 0 |
| THUMPD1 | Q9NXG2 | 264410.56 | 471313.25 | 164396.39 | 0 | 0 |
| THUMPD3 | Q9BV44 | 0 | 0 | 0 | 0 | 0 |
| THY1 | P04216 | 0 | 1044656 | 654641.8 | 313637.5 | 0 |
| THYN1 | Q9P016 | 0 | 0 | 0 | 0 | 0 |
| TIA1 | P31483 | 483158.725 | 258424.7 | 142299.5 | 129258.43 | 63105.605 |
| TIA1 | P31483-2 | 536049.64 | 337319.22 | 227729.73 | 199275.36 | 110120.88 |
| TIAL1 | Q01085-2 | 546806.27 | 322501.22 | 263807.34 | 203501.55 | 0 |
| TICAM2 | Q86XR7-2 | 0 | 143071.906 | 713629.9 | 167633.578 | 169569.893 |
| TIGAR | Q9NQ88 | 0 | 0 | 0 | 0 | 0 |
| TIMM13 | Q9Y5L4 | 0 | 0 | 0 | 0 | 0 |
| TIMM17B | O60830-2 | 0 | 0 | 0 | 41363.35 | 46281.215 |
| TIMM21 | Q9BVV7 | 0 | 0 | 0 | 0 | 0 |
| TIMM22 | Q9Y584 | 0 | 0 | 0 | 0 | 0 |
| TIMM23 | O14925 | 0 | 89953.43 | 74320.57 | 67697.336 | 56169.473 |
| TIMM44 | O43615 | 132447.02 | 222813.98 | 294420.16 | 0 | 0 |
| TIMM50 | Q3ZCQ8-2 | 0 | 89130.055 | 81697.87 | 65023.113 | 70300.055 |
| TIMM8A | O60220 | 0 | 0 | 0 | 0 | 0 |
| TIMMDC1 | Q9NPL8 | 0 | 0 | 0 | 0 | 0 |
| TIMP2 | P16035 | 0 | 0 | 92528.41 | 156392.11 | 83065.81 |
| TINAGL1 | Q9GZM7 | 0 | 0 | 0 | 0 | 0 |
| TIPRL | O75663 | 256140.48 | 0 | 229799.28 | 320739.8 | 214514.55 |
| TIPRL | O75663-2 | 0 | 0 | 0 | 0 | 0 |
| TJAP1 | Q5JTD0-2 | 0 | 0 | 0 | 0 | 0 |
| TJP1 | Q07157-2 | 82437.359 | 65026.03 | 91007.555 | 199776.36 | 161112.697 |
| TKFC | Q3LXA3 | 108134.01 | 0 | 114725.18 | 131373.86 | 89421.75 |
| TKT | P29401-2 | 1748511.722 | 990951.1 | 1293944.2 | 854740.94 | 746815 |
| TLDC2 | A0PJX2 | 0 | 0 | 0 | 0 | 0 |
| TLE1 | Q04724 | 56555.062 | 0 | 33548.062 | 0 | 0 |
| TLE3 | Q04726-2 | 0 | 0 | 0 | 0 | 0 |
| TLE5 | Q08117-2 | 0 | 0 | 0 | 0 | 0 |
| TLK2 | Q86UE8-2 | 0 | 0 | 0 | 0 | 0 |
| TLN1 | Q9Y490 | 535573.054 | 469049.392 | 705494.114 | 758007.877 | 485513.032 |
| TLN2 | Q9Y4G6 | 374051.84 | 542260.859 | 412325.972 | 410546.38 | 373292.73 |
| TM6SF1 | Q9BZW5 | 0 | 0 | 0 | 0 | 0 |

| Gene | ID | s1_16 | s2_21 | s2_22 | s2_23 | s3_31 |
|---|---|---|---|---|---|---|
| TM7SF2 | O76062-2 | 0 | 0 | 0 | 0 | 0 |
| TM9SF1 | O15321-2 | 0 | 0 | 0 | 0 | 0 |
| TM9SF2 | Q99805 | 64141.41 | 62663.8 | 172922.52 | 177252.062 | 109107.21 |
| TM9SF3 | Q9HD45 | 0 | 0 | 0 | 0 | 0 |
| TM9SF4 | Q92544 | 0 | 274459.16 | 271169.84 | 206774.31 | 0 |
| TMA16 | Q96EY4 | 179156.52 | 0 | 96779.02 | 0 | 0 |
| TMBIM6 | P55061-2 | 0 | 0 | 0 | 0 | 0 |
| TMCC1 | O94876 | 0 | 0 | 0 | 0 | 0 |
| TMCO1 | Q9UM00-1 | 0 | 0 | 0 | 0 | 0 |
| TMED1 | Q13445 | 0 | 0 | 0 | 0 | 0 |
| TMED10 | P49755 | 577340.88 | 264202.585 | 460648.764 | 558328.04 | 567543.39 |
| TMED2 | Q15363 | 0 | 187681.106 | 320922.12 | 162348.22 | 319472.082 |
| TMED3 | Q9Y3Q3 | 0 | 0 | 31333.953 | 55064.285 | 53537.203 |
| TMED4 | Q7Z7H5-3 | 0 | 135997.79 | 291474.53 | 137424.066 | 187965.702 |
| TMED5 | Q9Y3A6 | 0 | 0 | 0 | 0 | 0 |
| TMED9 | Q9BVK6 | 159777.02 | 222477.71 | 301452.8 | 272524.564 | 209318.85 |
| TMEM101 | Q96IK0 | 0 | 0 | 0 | 0 | 0 |
| TMEM109 | Q9BVC6 | 0 | 0 | 0 | 0 | 0 |
| TMEM11 | P17152 | 0 | 0 | 0 | 0 | 0 |
| TMEM115 | Q12893 | 0 | 0 | 0 | 0 | 0 |
| TMEM119 | Q4V9L6 | 0 | 356885.94 | 128279.44 | 0 | 0 |
| TMEM120A | Q9BXJ8-2 | 0 | 0 | 0 | 0 | 0 |
| TMEM120B | A0PK00 | 0 | 0 | 0 | 0 | 0 |
| TMEM126A | Q9H061 | 0 | 0 | 0 | 0 | 0 |
| TMEM126B | Q8IUX1-2 | 0 | 0 | 0 | 0 | 0 |
| TMEM128 | Q5BJH2 | 0 | 0 | 0 | 0 | 0 |
| TMEM131 | Q92545 | 0 | 26595.455 | 32527.84 | 26349.73 | 0 |
| TMEM143 | Q96AN5 | 0 | 0 | 0 | 0 | 0 |
| TMEM147 | Q9BVK8-2 | 0 | 0 | 0 | 0 | 0 |
| TMEM14C | Q9P0S9 | 0 | 0 | 0 | 0 | 0 |
| TMEM159 | Q96B96-2 | 0 | 0 | 0 | 0 | 0 |
| TMEM165 | Q9HC07 | 0 | 32376.543 | 37620.562 | 31886.049 | 0 |
| TMEM167A | Q8TBQ9 | 0 | 0 | 0 | 0 | 0 |
| TMEM168 | Q9H0V1-2 | 0 | 0 | 0 | 0 | 0 |
| TMEM186 | Q96B77 | 0 | 0 | 0 | 0 | 0 |
| TMEM192 | Q8IY95-2 | 0 | 0 | 0 | 0 | 0 |
| TMEM199 | Q8N511 | 0 | 0 | 0 | 0 | 0 |
| TMEM201 | Q5SNT2-2 | 0 | 0 | 0 | 0 | 0 |
| TMEM205 | Q6UW68 | 0 | 0 | 0 | 0 | 0 |
| TMEM209 | Q96SK2-2 | 0 | 29651.713 | 47125.67 | 0 | 0 |
| TMEM214 | Q6NUQ4-2 | 0 | 38331.164 | 35729.445 | 0 | 0 |
| TMEM230 | Q96A57-2 | 0 | 0 | 0 | 0 | 0 |
| TMEM231 | Q9H6L2-2 | 0 | 0 | 0 | 0 | 0 |

| Gene | ID | s1_16 | s2_21 | s2_22 | s2_23 | s3_31 |
|---|---|---|---|---|---|---|
| TMEM245 | Q9H330 | 0 | 0 | 0 | 0 | 0 |
| TMEM256 | Q8N2U0 | 0 | 0 | 0 | 0 | 0 |
| TMEM260 | Q9NX78 | 0 | 0 | 0 | 0 | 0 |
| TMEM263 | Q8WUH6 | 58250.88 | 279182.47 | 277457.13 | 170745.461 | 37733.242 |
| TMEM30A | Q9NV96 | 0 | 0 | 0 | 0 | 0 |
| TMEM33 | P57088 | 0 | 0 | 0 | 0 | 0 |
| TMEM35A | Q53FP2 | 0 | 0 | 0 | 0 | 0 |
| TMEM38A | Q9H6F2 | 0 | 0 | 0 | 0 | 0 |
| TMEM38B | Q9NVV0 | 0 | 0 | 0 | 0 | 0 |
| TMEM39A | Q9NV64 | 0 | 0 | 0 | 0 | 0 |
| TMEM41B | Q5BJD5 | 0 | 0 | 0 | 0 | 0 |
| TMEM43 | Q9BTV4 | 256627.18 | 291620.28 | 725182.88 | 691346.42 | 585347.93 |
| TMEM59L | Q9UK28 | 0 | 0 | 0 | 0 | 0 |
| TMEM65 | Q6PI78 | 0 | 0 | 0 | 0 | 0 |
| TMEM68 | Q96MH6 | 0 | 0 | 0 | 0 | 0 |
| TMEM70 | Q9BUB7-2 | 0 | 0 | 0 | 0 | 0 |
| TMEM9 | Q9P0T7 | 0 | 0 | 0 | 0 | 0 |
| TMLHE | Q9NVH6-2 | 0 | 0 | 56531.164 | 0 | 0 |
| TMOD1 | P28289 | 0 | 0 | 247009.9 | 552591.773 | 619112.33 |
| TMOD2 | Q9NZR1 | 0 | 0 | 57113.6 | 0 | 97032.89 |
| TMOD3 | Q9NYL9 | 396181.6 | 281126.12 | 222982.77 | 301172.56 | 174857.28 |
| TMOD4 | Q9NZQ9 | 0 | 0 | 0 | 0 | 0 |
| TMPO | P42166 | 1761046.4 | 897052.408 | 1209774.7 | 1047310.05 | 1079678.91 |
| TMPO | P42167 | 1727946.17 | 829926.44 | 1337057.82 | 1002976.385 | 1074176.45 |
| TMPPE | Q6ZT21-2 | 0 | 0 | 0 | 0 | 0 |
| TMSB10 | P63313 | 1336823.2 | 442009.94 | 475874 | 0 | 0 |
| TMSB15A | P0CG34 | 0 | 0 | 0 | 0 | 0 |
| TMSB4X | P62328 | 0 | 177686.223 | 263596.78 | 0 | 0 |
| TMTC3 | Q6ZXV5-2 | 0 | 30081.898 | 48000.996 | 34996.934 | 0 |
| TMUB1 | Q9BVT8 | 0 | 0 | 0 | 0 | 0 |
| TMUB2 | Q71RG4-2 | 0 | 0 | 0 | 0 | 0 |
| TMX1 | Q9H3N1 | 0 | 0 | 0 | 0 | 0 |
| TMX2 | Q9Y320 | 0 | 25417.135 | 34375.066 | 0 | 0 |
| TMX3 | Q96JJ7 | 0 | 0 | 0 | 0 | 0 |
| TMX4 | Q9H1E5 | 0 | 0 | 50876.863 | 78925.79 | 0 |
| TNC | P24821-2 | 182390.14 | 0 | 114438.44 | 147225.83 | 0 |
| TNC | P24821 | 120570.473 | 210822.444 | 197153.31 | 272319.832 | 77482.17 |
| TNC | P24821-4 | 120570.178 | 210908.75 | 197103.876 | 272940.98 | 77073.69 |
| TNFAIP8 | O95379-2 | 0 | 0 | 103705.88 | 0 | 0 |
| TNIK | Q9UKE5-3 | 198013.52 | 0 | 0 | 0 | 85151.63 |
| TNIP1 | Q15025-2 | 0 | 0 | 0 | 0 | 0 |
| TNKS1BP1 | Q9C0C2 | 26279.285 | 146298.571 | 99178.44 | 159362.125 | 145149.316 |
| TNMD | Q9H2S6-2 | 0 | 0 | 0 | 0 | 0 |

| Gene | ID | s1_16 | s2_21 | s2_22 | s2_23 | s3_31 |
|---|---|---|---|---|---|---|
| TNMD | Q9H2S6-3 | 0 | 106829.31 | 127602.91 | 208593.19 | 135270.6 |
| TNN | Q9UQP3 | 0 | 0 | 0 | 0 | 0 |
| TNNC1 | P63316 | 0 | 13782621 | 2698344.8 | 3260827.8 | 2245544.8 |
| TNNC2 | P02585 | 0 | 886782.5 | 3368712 | 4487457.5 | 5809594.5 |
| TNNI1 | P19237 | 0 | 1793680.365 | 2504592.95 | 1333054.614 | 559684.61 |
| TNNI2 | P48788-2 | 0 | 1122502 | 1025394.1 | 1662801.566 | 908221.434 |
| TNNT1 | P13805-2 | 0 | 1156154.6 | 1511871.93 | 721594.94 | 621436.3 |
| TNNT2 | P45379-10 | 0 | 152938.8 | 468886.2 | 156372.75 | 734234.5 |
| TNNT3 | P45378-2 | 0 | 2438548.71 | 2436705.548 | 2813399.375 | 4072858.25 |
| TNNT3 | P45378-4 | 0 | 2413128.823 | 2137576.266 | 3226642.805 | 4385654.664 |
| TNNT3 | P45378-5 | 0 | 2373092.2 | 2422246.2 | 2732056 | 3961249 |
| TNNT3 | P45378-6 | 0 | 2438549.38 | 2478744.126 | 2801077.07 | 4053175.69 |
| TNPO1 | Q92973-2 | 249339.7 | 366247.393 | 402291.562 | 362214.33 | 223119.994 |
| TNPO2 | O14787-2 | 196069.16 | 298091.432 | 222984.986 | 224558.853 | 144146.77 |
| TNPO3 | Q9Y5L0-3 | 0 | 0 | 0 | 0 | 0 |
| TNPO3 | Q9Y5L0-1 | 0 | 0 | 0 | 0 | 0 |
| TNRC6B | Q9UPQ9-1 | 0 | 0 | 0 | 0 | 0 |
| TNRC6C | Q9HCJ0-2 | 0 | 0 | 0 | 0 | 0 |
| TNS1 | Q9HBL0 | 88461.055 | 56175.125 | 0 | 39365.277 | 48493.945 |
| TNS2 | Q63HR2-4 | 16308.779 | 178061.06 | 159980.83 | 0 | 0 |
| TNS2 | Q63HR2-2 | 0 | 0 | 0 | 0 | 0 |
| TNS3 | Q68CZ2 | 176196.123 | 103961.11 | 267913.246 | 206253.864 | 69531 |
| TNXB | P22105-1 | 0 | 80968.14 | 176984.274 | 347822.71 | 294132.806 |
| TOLLIP | Q9H0E2 | 141730.666 | 0 | 118464.84 | 136109.014 | 0 |
| TOM1 | O60784 | 117925.94 | 0 | 65923.41 | 123827.06 | 121816.6 |
| TOM1 | O60784-2 | 0 | 0 | 0 | 0 | 0 |
| TOM1L2 | Q6ZVM7-3 | 0 | 0 | 295903.84 | 0 | 0 |
| TOMM20 | Q15388 | 0 | 0 | 0 | 0 | 0 |
| TOMM22 | Q9NS69 | 251316.53 | 239168.3 | 369369.72 | 284540.47 | 232277.34 |
| TOMM34 | Q15785 | 598058.166 | 0 | 219550.11 | 207123.78 | 0 |
| TOMM40 | O96008-2 | 0 | 0 | 0 | 0 | 0 |
| TOMM40 | O96008 | 62805.234 | 160785.91 | 119192.328 | 121260.055 | 171202.495 |
| TOMM40L | Q969M1-2 | 0 | 0 | 0 | 0 | 0 |
| TOMM6 | Q96B49 | 0 | 0 | 62282.81 | 88784.97 | 107796.6 |
| TOMM7 | Q9P0U1 | 0 | 0 | 0 | 0 | 47892.4 |
| TOMM70 | O94826 | 318872.673 | 266088.86 | 238072.56 | 334660.094 | 230383.28 |
| TONSL | Q96HA7-2 | 0 | 0 | 0 | 0 | 0 |
| TOP1 | P11387 | 446756.37 | 422818.06 | 319645.66 | 157569.69 | 46910.145 |
| TOP2A | P11388-2 | 0 | 335764.72 | 225741.27 | 191515.53 | 0 |
| TOP2B | Q02880-2 | 517810.58 | 432365.616 | 398043.53 | 284851.37 | 173172.38 |
| TOR1AIP1 | Q5JTV8-3 | 0 | 70492.27 | 157545.184 | 53316.543 | 0 |
| TOR1AIP2 | Q8NFQ8 | 0 | 0 | 0 | 0 | 0 |
| TOR1B | O14657 | 0 | 0 | 0 | 0 | 0 |

| Gene | ID | s1_16 | s2_21 | s2_22 | s2_23 | s3_31 |
|---|---|---|---|---|---|---|
| TOX4 | O94842-2 | 49648.17 | 0 | 0 | 0 | 0 |
| TP53BP1 | Q12888-2 | 492035.538 | 480595.407 | 441624.83 | 248333.075 | 106653.34 |
| TP53BP2 | Q13625-2 | 0 | 0 | 0 | 0 | 0 |
| TP53I3 | Q53FA7 | 477213.16 | 1353293.6 | 412862.5 | 0 | 0 |
| TP53RK | Q96S44 | 0 | 0 | 0 | 0 | 0 |
| TPBG | Q13641 | 0 | 0 | 0 | 0 | 0 |
| TPD52 | P55327-2 | 0 | 0 | 0 | 0 | 0 |
| TPD52L1 | Q16890-5 | 0 | 0 | 0 | 0 | 0 |
| TPD52L1 | Q16890-2 | 0 | 0 | 0 | 0 | 0 |
| TPD52L2 | O43399-2 | 746269.295 | 1127801.5 | 1537248.5 | 697742.61 | 349256.806 |
| TPI1 | P60174-1 | 19740923.22 | 18002480.27 | 17404037.27 | 10892550.41 | 5201621.96 |
| TPM1 | P09493 | 2682514.66 | 21869302 | 15285778 | 6407970.594 | 1477866.2 |
| TPM1 | P09493-10 | 935413.3 | 7593583.5 | 5131763.5 | 2063496.5 | 367215.84 |
| TPM1 | P09493-5 | 1094204.2 | 8843375 | 4797525.5 | 1642217.5 | 555529 |
| TPM1 | P09493-6 | 2186447 | 21296590 | 12597136 | 5894270 | 1839715.2 |
| TPM1 | P09493-9 | 1253357.39 | 8385673 | 5490964.5 | 1985555.4 | 396249.03 |
| TPM1 | P09493-4 | 0 | 0 | 0 | 0 | 0 |
| TPM2 | P07951 | 1440310.15 | 15685014 | 14810525 | 5659037 | 1087499.4 |
| TPM2 | P07951-2 | 2349069.86 | 17679758 | 17268020 | 5741905.5 | 1074273.8 |
| TPM3 | P06753 | 3355308.16 | 18230142 | 15085945 | 6974639.73 | 1591911.5 |
| TPM3 | P06753-5 | 1515361.87 | 9793143.188 | 8597132 | 2717951.5 | 587402.6 |
| TPM3 | P06753-6 | 3009973 | 20268284 | 18906278 | 7177455 | 1520395.6 |
| TPM4 | P67936 | 2251209.13 | 15174058 | 18816900 | 7028731.227 | 1473549.9 |
| TPMT | P51580 | 0 | 0 | 0 | 0 | 0 |
| TPP1 | O14773-2 | 0 | 334477.47 | 263459.34 | 80425.52 | 0 |
| TPP2 | P29144 | 312851.2 | 146846.88 | 252529.94 | 373699.38 | 276910.5 |
| TPPP | O94811 | 0 | 0 | 0 | 0 | 0 |
| TPPP3 | Q9BW30 | 0 | 632712.75 | 783722.6 | 926554.56 | 361410.72 |
| TPR | P12270 | 431046.765 | 359330.008 | 199503.568 | 360179.514 | 359804.95 |
| TPRG1L | Q5T0D9-2 | 0 | 0 | 0 | 0 | 0 |
| TPRKB | Q9Y3C4-3 | 0 | 0 | 96194.33 | 0 | 0 |
| TPSB2 | P20231 | 0 | 0 | 0 | 0 | 0 |
| TPT1 | P13693 | 807648.27 | 706707.94 | 791976.6 | 752133.25 | 577510.75 |
| TRA2A | Q13595-3 | 122322.06 | 282131 | 350342.97 | 193536.62 | 127755.586 |
| TRA2A | Q13595-2 | 0 | 0 | 0 | 0 | 0 |
| TRA2B | P62995 | 714239.1 | 420571.97 | 1811112.9 | 1416200.4 | 872114.25 |
| TRA2B | P62995-3 | 922846.55 | 238973.373 | 93974.414 | 244690.517 | 193911.276 |
| TRAF6 | Q9Y4K3 | 0 | 0 | 0 | 0 | 0 |
| TRAFD1 | O14545 | 0 | 0 | 0 | 0 | 0 |
| TRAM1 | Q15629-2 | 0 | 0 | 0 | 0 | 0 |
| TRAM2 | Q15035 | 0 | 0 | 37364.883 | 25514.48 | 0 |
| TRAP1 | Q12931-2 | 1963307.3 | 4506686.4 | 1173885.9 | 854417.9 | 246972.39 |
| TRAPPC11 | Q7Z392-3 | 0 | 0 | 0 | 0 | 0 |

| Gene | ID | s1_16 | s2_21 | s2_22 | s2_23 | s3_31 |
|---|---|---|---|---|---|---|
| TRAPPC12 | Q8WVT3 | 0 | 0 | 0 | 0 | 0 |
| TRAPPC2 | P0DI81 | 0 | 0 | 0 | 0 | 0 |
| TRAPPC2L | Q9UL33-2 | 0 | 0 | 0 | 0 | 0 |
| TRAPPC3 | O43617 | 0 | 0 | 0 | 0 | 0 |
| TRAPPC4 | Q9Y296 | 0 | 0 | 0 | 0 | 0 |
| TRAPPC6B | Q86SZ2 | 0 | 0 | 0 | 0 | 67453.66 |
| TRAPPC9 | Q96Q05-2 | 0 | 0 | 0 | 0 | 0 |
| TRDN | Q13061 | 0 | 0 | 0 | 5713.3994 | 11059.795 |
| TRERF1 | Q96PN7-4 | 0 | 0 | 0 | 0 | 0 |
| TREX2 | Q9BQ50-1 | 0 | 0 | 0 | 0 | 0 |
| TRIM16 | O95361 | 0 | 0 | 57791.137 | 66474.13 | 70008.945 |
| TRIM2 | Q9C040-2 | 168134.9 | 0 | 176188.86 | 106830.4 | 53765.547 |
| TRIM21 | P19474 | 0 | 0 | 0 | 0 | 0 |
| TRIM24 | O15164 | 0 | 0 | 0 | 0 | 0 |
| TRIM24 | O15164-2 | 34648.81 | 0 | 0 | 0 | 0 |
| TRIM25 | Q14258 | 0 | 0 | 62917.957 | 0 | 0 |
| TRIM26 | Q12899 | 0 | 0 | 0 | 0 | 0 |
| TRIM28 | Q13263 | 3420500.28 | 2628758.94 | 2154577.036 | 1512235.88 | 728467.52 |
| TRIM29 | Q14134-2 | 0 | 0 | 0 | 0 | 0 |
| TRIM32 | Q13049 | 0 | 0 | 0 | 0 | 0 |
| TRIM33 | Q9UPN9-2 | 0 | 0 | 0 | 0 | 0 |
| TRIM33 | Q9UPN9 | 0 | 0 | 0 | 0 | 0 |
| TRIM54 | Q9BYV2 | 0 | 0 | 163338.67 | 0 | 455841.28 |
| TRIM54 | Q9BYV2-2 | 0 | 0 | 0 | 0 | 0 |
| TRIM55 | Q9BYV6-2 | 0 | 0 | 264076.4 | 434370.546 | 530159.32 |
| TRIM58 | Q8NG06 | 0 | 0 | 0 | 0 | 0 |
| TRIM59 | Q8IWR1 | 0 | 27574.363 | 44543.473 | 32034.898 | 0 |
| TRIM63 | Q969Q1 | 0 | 0 | 0 | 240154.5 | 377519.598 |
| TRIM65 | Q6PJ69 | 0 | 0 | 0 | 0 | 0 |
| TRIM72 | Q6ZMU5 | 0 | 93854.66 | 549452.56 | 1011993.336 | 898368.071 |
| TRIO | O75962 | 0 | 0 | 94467.54 | 134939.31 | 118154.86 |
| TRIO | O75962-2 | 0 | 0 | 0 | 0 | 48963.242 |
| TRIOBP | Q9H2D6-2 | 0 | 0 | 0 | 0 | 0 |
| TRIOBP | Q9H2D6-3 | 0 | 0 | 0 | 36879.99 | 0 |
| TRIP10 | Q15642 | 0 | 0 | 0 | 115802.75 | 0 |
| TRIP11 | Q15643-2 | 0 | 0 | 0 | 52356.484 | 62682.734 |
| TRIP12 | Q14669-2 | 0 | 0 | 54467.227 | 61045.992 | 57756.74 |
| TRIP13 | Q15645 | 0 | 0 | 0 | 0 | 0 |
| TRIP4 | Q15650 | 0 | 0 | 0 | 0 | 0 |
| TRIP6 | Q15654 | 0 | 0 | 0 | 43299.477 | 48978.82 |
| TRIQK | Q629K1 | 0 | 0 | 0 | 0 | 0 |
| TRMT1 | Q9NXH9-2 | 0 | 0 | 74766.57 | 0 | 0 |
| TRMT10C | Q7L0Y3 | 293122.5 | 0 | 227083.25 | 0 | 298015.53 |

| Gene | ID | s1_16 | s2_21 | s2_22 | s2_23 | s3_31 |
|---|---|---|---|---|---|---|
| TRMT11 | Q7Z4G4-2 | 0 | 0 | 0 | 0 | 0 |
| TRMT112 | Q9UI30 | 0 | 319323.3 | 388816.75 | 0 | 0 |
| TRMT1L | Q7Z2T5 | 0 | 0 | 0 | 0 | 0 |
| TRMT5 | Q32P41 | 0 | 0 | 0 | 0 | 0 |
| TRMT6 | Q9UJA5 | 0 | 0 | 0 | 0 | 0 |
| TRMT61A | Q96FX7 | 53223.33 | 0 | 84714.04 | 0 | 0 |
| TRMT9B | Q9P272 | 0 | 0 | 0 | 0 | 0 |
| TRNT1 | Q96Q11-2 | 133574.05 | 0 | 155332.94 | 0 | 0 |
| TRO | Q12816-2 | 0 | 0 | 0 | 0 | 0 |
| TRPC7 | Q9HCX4-2 | 0 | 0 | 0 | 0 | 0 |
| TRPS1 | Q9UHF7-2 | 0 | 0 | 0 | 0 | 0 |
| TRPT1 | Q86TN4-2 | 0 | 0 | 0 | 0 | 0 |
| TRPV4 | Q9HBA0-2 | 0 | 0 | 0 | 0 | 0 |
| TRRAP | Q9Y4A5-2 | 0 | 30967.092 | 112513.887 | 24430.58 | 24894.695 |
| TSC1 | Q92574-2 | 0 | 0 | 0 | 0 | 0 |
| TSC2 | P49815-2 | 0 | 0 | 0 | 0 | 0 |
| TSC22D1 | Q15714 | 0 | 0 | 0 | 0 | 0 |
| TSC22D1 | Q15714-2 | 0 | 0 | 0 | 0 | 0 |
| TSC22D1 | Q15714-3 | 0 | 0 | 0 | 0 | 0 |
| TSC22D2 | O75157-2 | 0 | 0 | 0 | 0 | 68191.08 |
| TSC22D3 | Q99576-3 | 0 | 0 | 0 | 0 | 0 |
| TSC22D4 | Q9Y3Q8 | 0 | 0 | 0 | 0 | 0 |
| TSFM | P43897 | 183085.69 | 158349.02 | 137140.55 | 0 | 0 |
| TSG101 | Q99816 | 0 | 45537.88 | 146479.88 | 148335.879 | 0 |
| TSN | Q15631 | 407030.62 | 226276.4 | 308876.4 | 270302.9 | 182014.17 |
| TSNAX | Q99598 | 591651.6 | 0 | 372845.94 | 340112.1 | 316195.88 |
| TSPAN14 | Q8NG11-2 | 0 | 0 | 0 | 0 | 0 |
| TSPAN18 | Q96SJ8 | 0 | 0 | 0 | 0 | 0 |
| TSPAN33 | Q86UF1 | 0 | 0 | 0 | 0 | 0 |
| TSPAN4 | O14817 | 0 | 0 | 0 | 0 | 0 |
| TSPAN6 | O43657 | 0 | 0 | 0 | 0 | 0 |
| TSPO | P30536 | 0 | 0 | 45286.47 | 0 | 0 |
| TSPYL5 | Q86VY4 | 142328.5 | 0 | 68174.79 | 118283.3 | 125139.914 |
| TSR1 | Q2NL82 | 0 | 0 | 112773.766 | 0 | 0 |
| TST | Q16762 | 0 | 0 | 115034.66 | 0 | 0 |
| TSTA3 | Q13630 | 0 | 94528.94 | 84787.6 | 171209.95 | 141221.19 |
| TSTD1 | Q8NFU3-3 | 0 | 0 | 0 | 0 | 0 |
| TTC1 | Q99614 | 136586.3 | 0 | 147619.97 | 212942.05 | 125979.84 |
| TTC14 | Q96N46 | 0 | 0 | 0 | 0 | 0 |
| TTC17 | Q96AE7-2 | 0 | 0 | 0 | 0 | 0 |
| TTC30B | Q8N4P2 | 0 | 0 | 0 | 0 | 0 |
| TTC37 | Q6PGP7 | 0 | 35538.95 | 159413.813 | 140072.03 | 75726.914 |
| TTC38 | Q5R3I4 | 0 | 0 | 57332.184 | 0 | 0 |

| Gene | ID | s1_16 | s2_21 | s2_22 | s2_23 | s3_31 |
|---|---|---|---|---|---|---|
| TTC5 | Q8N0Z6 | 0 | 0 | 0 | 0 | 0 |
| TTC9C | Q8N5M4 | 0 | 0 | 0 | 0 | 0 |
| TTLL12 | Q14166 | 265446.38 | 128012.23 | 307338.3 | 243308.28 | 244609.7 |
| TTN | Q8WZ42-12 | 552181.8 | 1287380.98 | 1546450.73 | 1742995.78 | 1969504.95 |
| TTN | Q8WZ42-13 | 552181.8 | 1273252.78 | 1532093.25 | 1728181.03 | 1954904.37 |
| TTN | Q8WZ42-6 | 298039.29 | 535202.83 | 962267.03 | 1187335.6 | 1331940.94 |
| TTN | Q8WZ42-10 | 218808.39 | 356449.16 | 537069.3 | 490408.44 | 555561.9 |
| TTN | Q8WZ42-8 | 552181.8 | 783338.8 | 1025790.87 | 1207841.44 | 1436468.7 |
| TTR | P02766 | 129278.89 | 0 | 656539.25 | 5357245.147 | 1861266.336 |
| TTYH3 | Q9C0H2-2 | 0 | 0 | 0 | 0 | 0 |
| TUBA1A | Q71U36 | 17651391.5 | 12991059.9 | 23978355.83 | 26017157.27 | 21800846.44 |
| TUBA1B | P68363 | 15415106.3 | 10278071.72 | 19828062.4 | 22910237.64 | 17615329.72 |
| TUBA1C | Q9BQE3 | 16109027.3 | 10340220.97 | 23312785.14 | 23359346.95 | 16343633.3 |
| TUBA3C | P0DPH7 | 8295431.5 | 7138494.5 | 15725616 | 14536473 | 9767360 |
| TUBA3E | Q6PEY2 | 1653697 | 2145327.5 | 1327834.2 | 2445145.2 | 2328153 |
| TUBA4A | P68366 | 7598813.5 | 5617627.8 | 9028070.6 | 10233810.8 | 7802947.2 |
| TUBA4A | P68366-2 | 524345.44 | 150204.3 | 234453.34 | 177758.38 | 214128.86 |
| TUBA8 | Q9NY65 | 7395357.48 | 4479928.9 | 11376190.28 | 10411659.07 | 8107244.4 |
| TUBB | P07437 | 12526995 | 10526213.4 | 17726840.62 | 16990989.88 | 9207147.58 |
| TUBB1 | Q9H4B7 | 10262197 | 22714790.62 | 14410387.62 | 2863480.46 | 1356304.895 |
| TUBB2A | Q13885 | 11145603 | 8570258.08 | 19000877.22 | 17607451.62 | 9390881 |
| TUBB2B | Q9BVA1 | 11227441.2 | 8137375.08 | 18164500.42 | 16661858.12 | 8902906.1 |
| TUBB3 | Q13509 | 10914109.18 | 8353865.37 | 17885973.87 | 16479143.92 | 9245969.09 |
| TUBB4A | P04350 | 8182915.5 | 11107110.85 | 10806132.1 | 9367069.17 | 4363799.48 |
| TUBB4B | P68371 | 9076838 | 8909002.47 | 14558219.43 | 12835199.91 | 6588463.03 |
| TUBB6 | Q9BUF5 | 3695318.4 | 6305454.267 | 4094305.268 | 2565100.17 | 1252668.48 |
| TUBB8 | Q3ZCM7 | 4363517.68 | 7818938.14 | 6739308.95 | 5662050.75 | 2198672.27 |
| TUBB8B | A6NNZ2 | 2228475.8 | 5377615 | 6033323.5 | 5401195.5 | 1814933.2 |
| TUBG1 | P23258 | 200483.12 | 0 | 104443.01 | 145802.97 | 104078.88 |
| TUBGCP2 | Q9BSJ2-4 | 0 | 0 | 74646.231 | 87973.564 | 0 |
| TUBGCP3 | Q96CW5-2 | 0 | 48845.8 | 93941.5 | 33924.46 | 41665.516 |
| TUBGCP5 | Q96RT8-2 | 0 | 0 | 0 | 0 | 0 |
| TUBGCP6 | Q96RT7-2 | 0 | 0 | 0 | 0 | 0 |
| TUFM | P49411 | 975930.998 | 1098384 | 1270082.54 | 736694.936 | 337557.05 |
| TUSC3 | Q13454-2 | 0 | 0 | 0 | 0 | 0 |
| TUT1 | Q9H6E5 | 0 | 0 | 0 | 0 | 0 |
| TUT4 | Q5TAX3 | 0 | 0 | 0 | 0 | 0 |
| TWF1 | Q12792 | 95079.35 | 497690.53 | 174105.5 | 153030.64 | 62019.973 |
| TWF1 | Q12792-4 | 0 | 0 | 0 | 0 | 0 |
| TWF2 | Q6IBS0 | 447665.134 | 152450.8 | 257711.94 | 296348.06 | 187680.5 |
| TWIST1 | Q15672 | 0 | 0 | 0 | 0 | 0 |
| TXLNA | P40222 | 0 | 262901.75 | 162436.47 | 80193.96 | 0 |
| TXLNB | Q8N3L3 | 0 | 0 | 66367.945 | 306582.99 | 274711.894 |

| Gene | ID | s1_16 | s2_21 | s2_22 | s2_23 | s3_31 |
|---|---|---|---|---|---|---|
| TXN | P10599 | 420329.97 | 1041725.06 | 1157701.8 | 700324.25 | 0 |
| TXN2 | Q99757 | 278459.2 | 0 | 186622.2 | 307196.9 | 330617.9 |
| TXNDC12 | O95881 | 403559.2 | 211616.39 | 441007.5 | 192020.83 | 0 |
| TXNDC15 | Q96J42-2 | 0 | 0 | 0 | 0 | 0 |
| TXNDC17 | Q9BRA2 | 867615.25 | 211648.19 | 426719.06 | 399308.06 | 186710.7 |
| TXNDC5 | Q8NBS9 | 716368.8 | 231478.56 | 1268617.9 | 954899.7 | 773468.8 |
| TXNDC5 | Q8NBS9-2 | 94410.519 | 0 | 0 | 67368.375 | 54567.24 |
| TXNL1 | O43396 | 717369.784 | 222741.62 | 412437.1 | 353051.72 | 413347.44 |
| TXNL4A | P83876 | 0 | 0 | 0 | 0 | 0 |
| TXNRD1 | Q16881-2 | 573811.44 | 161887.88 | 260313.66 | 382951.97 | 374989.16 |
| TXNRD1 | Q16881 | 0 | 0 | 0 | 0 | 0 |
| TXNRD2 | Q9NNW7-2 | 0 | 0 | 0 | 0 | 0 |
| TYMP | P19971 | 0 | 0 | 0 | 0 | 0 |
| TYMS | P04818 | 100617.97 | 0 | 119511.77 | 0 | 0 |
| U2AF1L4 | Q8WU68-3 | 108998.375 | 0 | 0 | 0 | 0 |
| U2AF1L5 | P0DN76 | 620941.27 | 315265.72 | 415632.84 | 367962.56 | 311783.516 |
| U2AF2 | P26368-2 | 1584127.38 | 579057.2 | 1310518.6 | 1301326.97 | 818486.11 |
| U2SURP | O15042-2 | 103031.71 | 0 | 267153.11 | 0 | 0 |
| UACA | Q9BZF9-2 | 0 | 0 | 0 | 17039.79 | 0 |
| UAP1 | Q16222 | 139485.69 | 62766.63 | 88173.92 | 169274.27 | 0 |
| UBA1 | P22314-2 | 2208937.7 | 1072834.655 | 2628172.445 | 1864106.6 | 975607.3 |
| UBA1 | P22314 | 46042.367 | 56247.523 | 54599.938 | 64257.72 | 59546.336 |
| UBA2 | Q9UBT2 | 541909.366 | 251341.3 | 336133.03 | 353319.2 | 218231.53 |
| UBA3 | Q8TBC4-2 | 304461.25 | 210938.03 | 252278.25 | 285018.06 | 190901.72 |
| UBA5 | Q9GZZ9 | 190494.31 | 0 | 272810.9 | 340396.3 | 230298.25 |
| UBA5 | Q9GZZ9-2 | 0 | 0 | 0 | 0 | 0 |
| UBA6 | A0AVT1 | 354327.06 | 278494.7 | 342772.16 | 490648.03 | 395945.47 |
| UBA6 | A0AVT1-2 | 0 | 0 | 0 | 0 | 0 |
| UBAC1 | Q9BSL1 | 0 | 0 | 0 | 0 | 298907.66 |
| UBAC2 | Q8NBM4 | 0 | 0 | 26833.504 | 22086.807 | 0 |
| UBAP1 | Q9NZ09-2 | 0 | 0 | 0 | 0 | 0 |
| UBAP2 | Q5T6F2 | 39191.04 | 0 | 0 | 89850.375 | 77097.41 |
| UBAP2 | Q5T6F2-2 | 0 | 0 | 0 | 0 | 0 |
| UBAP2L | Q14157-1 | 300618.602 | 286482.485 | 591915.1 | 318328.83 | 183603.26 |
| UBAP2L | Q14157-5 | 110573.086 | 69254.16 | 62351.26 | 110736.1 | 94957.67 |
| UBASH3B | Q8TF42 | 0 | 0 | 0 | 0 | 0 |
| UBE2A | P49459 | 222359.86 | 0 | 139314.88 | 160892 | 59910.2 |
| UBE2B | P63146 | 0 | 0 | 0 | 0 | 0 |
| UBE2C | O00762 | 0 | 0 | 0 | 0 | 0 |
| UBE2D1 | P51668 | 0 | 0 | 0 | 0 | 0 |
| UBE2D3 | P61077-2 | 552883.06 | 113508.67 | 413135.75 | 919217.75 | 587195.9 |
| UBE2D4 | Q9Y2X8 | 569355.4 | 0 | 494932.3 | 981123.7 | 0 |
| UBE2E1 | P51965 | 0 | 0 | 0 | 0 | 0 |

| Gene | ID | s1_16 | s2_21 | s2_22 | s2_23 | s3_31 |
|---|---|---|---|---|---|---|
| UBE2E3 | Q969T4 | 0 | 365517.16 | 368000.44 | 159193.61 | 0 |
| UBE2G1 | P62253 | 228498.47 | 0 | 274327.75 | 116739.664 | 0 |
| UBE2G2 | P60604-2 | 0 | 0 | 0 | 0 | 58908.88 |
| UBE2H | P62256-2 | 0 | 0 | 0 | 0 | 0 |
| UBE2I | P63279 | 296749.06 | 144111.1 | 72894.71 | 219413.69 | 123098.33 |
| UBE2K | P61086 | 0 | 320369.16 | 436509.66 | 87357.414 | 0 |
| UBE2L3 | P68036-3 | 947176.475 | 157649.58 | 493736.72 | 519917.94 | 484940.12 |
| UBE2L5 | A0A1B0GUS4 | 752130.7 | 106560.85 | 415216.66 | 492366.84 | 372941.53 |
| UBE2L6 | O14933-2 | 0 | 0 | 54495.69 | 0 | 0 |
| UBE2M | P61081 | 0 | 425472.28 | 339385.1 | 208313.94 | 0 |
| UBE2N | P61088 | 2808387.17 | 1042056.815 | 2091319.8 | 1138252.5 | 619911.7 |
| UBE2O | Q9C0C9 | 0 | 0 | 108589.836 | 144989.28 | 74497.81 |
| UBE2Q1 | Q7Z7E8 | 0 | 0 | 0 | 0 | 0 |
| UBE2R2 | Q712K3 | 0 | 0 | 0 | 0 | 0 |
| UBE2S | Q16763 | 0 | 0 | 0 | 0 | 0 |
| UBE2V1 | Q13404-1 | 244666.38 | 785702.5 | 369085.47 | 161353.97 | 0 |
| UBE2V2 | Q15819 | 242706.85 | 605309.8 | 318884.47 | 145883.16 | 0 |
| UBE2Z | Q9H832-2 | 0 | 0 | 90026.4 | 0 | 0 |
| UBE3A | Q05086-3 | 87588.18 | 0 | 88708.33 | 0 | 74403.35 |
| UBE3A | Q05086 | 0 | 0 | 0 | 0 | 0 |
| UBE3A | Q05086-2 | 0 | 0 | 0 | 0 | 0 |
| UBE3C | Q15386 | 0 | 0 | 0 | 0 | 0 |
| UBE4A | Q14139-2 | 96644.195 | 30791.791 | 165287.09 | 0 | 0 |
| UBE4B | O95155-2 | 0 | 0 | 0 | 0 | 0 |
| UBFD1 | O14562 | 780731.18 | 0 | 394493.94 | 437235.12 | 340690.34 |
| UBL4A | P11441 | 0 | 0 | 0 | 0 | 0 |
| UBL5 | Q9BZL1 | 0 | 0 | 0 | 0 | 0 |
| UBL7 | Q96S82 | 0 | 0 | 0 | 96826.48 | 0 |
| UBLCP1 | Q8WVY7 | 284925.8 | 0 | 170839.64 | 0 | 0 |
| UBP1 | Q9NZI7-4 | 0 | 0 | 91178.24 | 0 | 0 |
| UBQLN1 | Q9UMX0 | 899410.83 | 201983.107 | 663784.37 | 776286.57 | 788643.86 |
| UBQLN2 | Q9UHD9 | 874563.98 | 323984.07 | 685969.55 | 855446.284 | 605117.01 |
| UBQLN4 | Q9NRR5 | 1020592.08 | 215213.306 | 591044.44 | 761631.625 | 747617.314 |
| UBR1 | Q8IWV7 | 0 | 0 | 0 | 0 | 0 |
| UBR3 | Q6ZT12-4 | 0 | 0 | 0 | 0 | 0 |
| UBR4 | Q5T4S7-2 | 0 | 33834 | 93174.124 | 147071.068 | 129286.314 |
| UBR5 | O95071-2 | 0 | 0 | 0 | 0 | 0 |
| UBR7 | Q8N806 | 203666.45 | 0 | 71090.66 | 0 | 0 |
| UBTD2 | Q8WUN7 | 0 | 0 | 33298.086 | 0 | 0 |
| UBTF | P17480-2 | 555874.4 | 116921.93 | 368382.1 | 0 | 0 |
| UBXN1 | Q04323 | 161723.98 | 54732.402 | 109869.82 | 88112.21 | 222059.28 |
| UBXN1 | Q04323-2 | 42669.777 | 0 | 0 | 0 | 0 |
| UBXN4 | Q92575 | 0 | 0 | 325057.47 | 39347.23 | 79183.83 |

| Gene | ID | s1_16 | s2_21 | s2_22 | s2_23 | s3_31 |
|---|---|---|---|---|---|---|
| UBXN6 | Q9BZV1-2 | 0 | 0 | 131328.75 | 172982.94 | 231551.66 |
| UBXN7 | O94888 | 242827.4 | 75191.44 | 265099.84 | 127409.234 | 0 |
| UCHL1 | P09936 | 1036951.41 | 1476450.1 | 1333122 | 221781.28 | 0 |
| UCHL3 | P15374 | 0 | 129709.86 | 203102.86 | 0 | 0 |
| UCHL5 | Q9Y5K5-2 | 0 | 0 | 103646.54 | 0 | 0 |
| UFC1 | Q9Y3C8 | 0 | 0 | 0 | 0 | 0 |
| UFD1 | Q92890-1 | 0 | 106424.78 | 114505.26 | 201713.84 | 92330.13 |
| UFL1 | O94874 | 76545.25 | 0 | 60913.45 | 91358.67 | 88803.41 |
| UFL1 | O94874-2 | 0 | 65151.51 | 46279.39 | 44936.54 | 46470.594 |
| UFM1 | P61960 | 630227.94 | 168349.45 | 1596185.5 | 830007.7 | 757570.9 |
| UFM1 | P61960-2 | 0 | 0 | 0 | 0 | 0 |
| UFSP2 | Q9NUQ7 | 0 | 0 | 54243.348 | 0 | 0 |
| UGDH | O60701 | 1218147.84 | 922056.4 | 1469630 | 886679.5 | 399783.9 |
| UGGT1 | Q9NYU2-2 | 236632.75 | 370350.84 | 282445.9 | 282170.84 | 195656.3 |
| UGP2 | Q16851 | 545467.812 | 406868.47 | 639882.5 | 759673.288 | 684201.94 |
| UGP2 | Q16851-2 | 0 | 0 | 0 | 0 | 0 |
| UGT2B15 | P54855 | 0 | 0 | 0 | 0 | 0 |
| UHRF1 | Q96T88-2 | 209863.807 | 72665.44 | 147146.97 | 0 | 0 |
| UHRF2 | Q96PU4 | 0 | 0 | 0 | 0 | 0 |
| ULBP3 | Q9BZM4 | 0 | 0 | 0 | 0 | 0 |
| UMOD | P07911-2 | 0 | 0 | 0 | 0 | 0 |
| UMPS | P11172 | 122597.88 | 135382.66 | 112825.64 | 124981.164 | 72678.984 |
| UMPS | P11172-2 | 0 | 0 | 0 | 0 | 0 |
| UNC119 | Q13432-2 | 0 | 0 | 0 | 0 | 0 |
| UNC119B | A6NIH7 | 150059.6 | 0 | 0 | 0 | 0 |
| UNC45A | Q9H3U1-2 | 0 | 0 | 546971.9 | 174100.98 | 100629.375 |
| UNC45B | Q8IWX7 | 0 | 327035.8 | 248834.38 | 626443.9 | 686592.94 |
| UNC45B | Q8IWX7-3 | 0 | 0 | 0 | 45134.16 | 49496.688 |
| UNC45B | Q8IWX7-2 | 0 | 0 | 0 | 0 | 0 |
| UNK | Q9C0B0 | 20256.533 | 0 | 0 | 0 | 0 |
| UPF1 | Q92900-2 | 311387.55 | 446999.864 | 241411.784 | 262192.01 | 161966.28 |
| UPF2 | Q9HAU5 | 0 | 0 | 0 | 0 | 0 |
| UPK1B | O75841 | 0 | 0 | 0 | 0 | 0 |
| UQCC2 | Q9BRT2 | 0 | 0 | 0 | 0 | 0 |
| UQCC3 | Q6UW78 | 0 | 0 | 0 | 0 | 0 |
| UQCR10 | Q9UDW1 | 0 | 0 | 0 | 0 | 0 |
| UQCR11 | O14957 | 0 | 0 | 0 | 0 | 0 |
| UQCRB | P14927 | 200666.77 | 135558.88 | 166905.854 | 128397.586 | 100998.68 |
| UQCRC1 | P31930 | 791884.01 | 1177988.654 | 705214.6 | 666602.412 | 657284.043 |
| UQCRC2 | P22695 | 749832.068 | 664894.44 | 862556.46 | 445803.6 | 341239.81 |
| UQCRFS1 | P47985 | 481224.692 | 249066.493 | 442723.16 | 560347.913 | 678702.162 |
| UQCRFS1P1 | P0C7P4 | 505145.17 | 129093.82 | 354546.45 | 541460.75 | 745833.63 |
| UQCRH | P07919 | 85746.785 | 143848.31 | 155021.31 | 80294.98 | 113379.14 |

| Gene | ID | s1_16 | s2_21 | s2_22 | s2_23 | s3_31 |
|---|---|---|---|---|---|---|
| UQCRQ | O14949 | 0 | 51747.375 | 0 | 0 | 0 |
| URI1 | O94763-2 | 0 | 0 | 0 | 0 | 0 |
| URM1 | Q9BTM9-2 | 0 | 0 | 0 | 0 | 0 |
| UROD | P06132 | 216945.88 | 156362.55 | 152353.64 | 272873 | 254964.52 |
| UROS | P10746 | 0 | 0 | 0 | 0 | 0 |
| USE1 | Q9NZ43-2 | 0 | 0 | 0 | 0 | 0 |
| USF1 | P22415 | 0 | 0 | 0 | 0 | 0 |
| USF1 | P22415-2 | 0 | 0 | 0 | 0 | 0 |
| USO1 | O60763 | 116154.28 | 279213.923 | 314412.316 | 213051.937 | 146285.363 |
| USO1 | O60763-2 | 113711.87 | 244469.45 | 293086 | 181335.95 | 132404.92 |
| USP10 | Q14694-2 | 43891.594 | 0 | 191674.95 | 163230.72 | 0 |
| USP11 | P51784 | 0 | 0 | 0 | 0 | 0 |
| USP13 | Q92995-2 | 0 | 0 | 159689.95 | 113055.71 | 0 |
| USP13 | Q92995 | 0 | 0 | 0 | 0 | 0 |
| USP14 | P54578 | 243474.98 | 626718.56 | 412353.38 | 317904.88 | 123533.66 |
| USP15 | Q9Y4E8-2 | 0 | 0 | 120814.21 | 0 | 125449.19 |
| USP19 | O94966-2 | 0 | 0 | 0 | 0 | 0 |
| USP2 | O75604 | 0 | 0 | 0 | 0 | 0 |
| USP22 | Q9UPT9-2 | 0 | 0 | 0 | 0 | 0 |
| USP24 | Q9UPU5 | 0 | 0 | 18923.518 | 8818.848 | 0 |
| USP28 | Q96RU2-2 | 0 | 0 | 0 | 0 | 0 |
| USP3 | Q9Y6I4-2 | 0 | 0 | 0 | 0 | 0 |
| USP39 | Q53GS9-2 | 246136.11 | 0 | 87716.695 | 167287.02 | 109268.61 |
| USP4 | Q13107-2 | 0 | 0 | 0 | 0 | 0 |
| USP40 | Q9NVE5-3 | 0 | 0 | 0 | 0 | 0 |
| USP46 | P62068-3 | 0 | 0 | 50818.21 | 0 | 0 |
| USP47 | Q96K76 | 276073.06 | 1199956.5 | 204704.12 | 222029.95 | 205730.77 |
| USP47 | Q96K76-2 | 0 | 0 | 0 | 0 | 0 |
| USP48 | Q86UV5 | 96975.84 | 0 | 59924.273 | 68088.57 | 0 |
| USP5 | P45974-2 | 600060.13 | 393601.7 | 411187.47 | 438394.632 | 319475.9 |
| USP7 | Q93009-3 | 291891.99 | 321927.34 | 186533.97 | 274687.16 | 169615.88 |
| USP9X | Q93008-1 | 0 | 36927.996 | 37821.684 | 114405.502 | 31326.643 |
| USP9Y | O00507 | 0 | 0 | 0 | 0 | 0 |
| UTP11 | Q9Y3A2 | 0 | 0 | 0 | 0 | 0 |
| UTP14A | Q9BVJ6-3 | 0 | 0 | 73635.23 | 0 | 0 |
| UTP14C | Q5TAP6 | 0 | 0 | 0 | 0 | 0 |
| UTP15 | Q8TED0-3 | 0 | 0 | 0 | 0 | 0 |
| UTP20 | O75691 | 0 | 0 | 0 | 0 | 0 |
| UTP23 | Q9BRU9-2 | 0 | 0 | 0 | 0 | 0 |
| UTP3 | Q9NQZ2 | 0 | 0 | 0 | 0 | 0 |
| UTP4 | Q969X6 | 0 | 0 | 84470.734 | 127057.717 | 0 |
| UTP6 | Q9NYH9 | 0 | 0 | 0 | 0 | 0 |
| UTRN | P46939-2 | 0 | 72025.386 | 125369.425 | 210864.508 | 195143.493 |

| Gene | ID | s1_16 | s2_21 | s2_22 | s2_23 | s3_31 |
|---|---|---|---|---|---|---|
| VAC14 | Q08AM6 | 0 | 110846.873 | 119379.454 | 125988.308 | 0 |
| VAMP2 | P63027 | 0 | 0 | 625303.276 | 112107.46 | 18023.488 |
| VAMP3 | Q15836 | 0 | 0 | 238397.33 | 74695.71 | 0 |
| VAMP5 | O95183 | 0 | 0 | 0 | 0 | 0 |
| VAMP7 | P51809 | 0 | 0 | 0 | 0 | 0 |
| VAMP7 | P51809-3 | 0 | 0 | 0 | 0 | 0 |
| VANGL1 | Q8TAA9-2 | 0 | 0 | 0 | 0 | 0 |
| VAPA | Q9P0L0 | 142245.11 | 0 | 97252.07 | 157650.14 | 215312.08 |
| VAPA | Q9P0L0-2 | 38989.04 | 47006.355 | 66590.2 | 53629.637 | 88926.688 |
| VAPB | O95292 | 0 | 371333.38 | 352529.673 | 27986.777 | 23618.55 |
| VARS1 | P26640 | 223991.16 | 375003.94 | 245568.03 | 203978.34 | 126239.19 |
| VASN | Q6EMK4 | 0 | 0 | 434132.88 | 0 | 0 |
| VASP | P50552 | 0 | 0 | 87116.445 | 78092.695 | 0 |
| VAT1 | Q99536 | 438470.06 | 2357524 | 621790.9 | 736455.94 | 656262 |
| VAT1L | Q9HCJ6 | 0 | 0 | 0 | 0 | 0 |
| VAV2 | P52735-2 | 0 | 0 | 0 | 0 | 0 |
| VBP1 | P61758 | 608563.4 | 297405.12 | 231700.19 | 628417.1 | 585447.7 |
| VCAN | P13611 | 4399920.48 | 1421547.54 | 2034075.403 | 1856088.293 | 750024.36 |
| VCL | P18206-2 | 511448.701 | 464082.1 | 556160.04 | 541913.85 | 424899.715 |
| VCP | P55072 | 2960953.99 | 1110435.527 | 2422126.246 | 2201556.39 | 1350055.581 |
| VDAC1 | P21796 | 2217635.01 | 1788543.91 | 1748733.85 | 1584472.545 | 1718637.69 |
| VDAC2 | P45880-1 | 350876.2 | 422745 | 327059.8 | 195302.14 | 0 |
| VDAC2 | P45880 | 806656.95 | 430486.95 | 343896.47 | 492637.84 | 634210.366 |
| VDAC3 | Q9Y277 | 748565.007 | 979245 | 972695.11 | 760734.99 | 748344.75 |
| VDAC3 | Q9Y277-2 | 737206.857 | 957383.8 | 972695.11 | 691697.14 | 669280.79 |
| VEZF1 | Q14119 | 0 | 0 | 0 | 0 | 0 |
| VEZT | Q9HBM0-2 | 0 | 0 | 0 | 0 | 0 |
| VIM | P08670 | 8246462.5 | 7155033.28 | 7522756.94 | 4929570.78 | 4637917.26 |
| VIRMA | Q69YN4-3 | 0 | 0 | 0 | 0 | 0 |
| VKORC1 | Q9BQB6-2 | 0 | 0 | 0 | 0 | 0 |
| VKORC1L1 | Q8N0U8 | 0 | 0 | 0 | 0 | 0 |
| VLDLR | P98155-2 | 0 | 0 | 0 | 0 | 0 |
| VLDLR | P98155 | 0 | 0 | 0 | 0 | 0 |
| VMA21 | Q3ZAQ7 | 0 | 0 | 0 | 0 | 0 |
| VMP1 | Q96GC9-2 | 0 | 0 | 0 | 0 | 0 |
| VPS13A | Q96RL7-2 | 0 | 0 | 0 | 0 | 0 |
| VPS13C | Q709C8-2 | 0 | 0 | 55611.62 | 0 | 70589.51 |
| VPS13D | Q5THJ4-2 | 0 | 0 | 0 | 0 | 0 |
| VPS16 | Q9H269-2 | 0 | 0 | 0 | 0 | 0 |
| VPS25 | Q9BRG1 | 0 | 0 | 52905.207 | 50246.96 | 106704.17 |
| VPS26A | O75436 | 170732.61 | 1391810.4 | 212769.06 | 246758.66 | 232145.55 |
| VPS26B | Q4G0F5 | 0 | 0 | 0 | 0 | 0 |
| VPS26C | O14972-2 | 0 | 0 | 0 | 0 | 0 |

| Gene | ID | s1_16 | s2_21 | s2_22 | s2_23 | s3_31 |
|---|---|---|---|---|---|---|
| VPS28 | Q9UK41 | 219743.64 | 60200.242 | 237948.355 | 288808.44 | 160328.172 |
| VPS29 | Q9UBQ0 | 155196.02 | 98164.65 | 196826.69 | 107727.83 | 82304.22 |
| VPS33A | Q96AX1 | 0 | 0 | 0 | 0 | 0 |
| VPS33B | Q9H267-2 | 0 | 0 | 0 | 0 | 0 |
| VPS35 | Q96QK1 | 497869.72 | 189728.747 | 599575.234 | 563302.78 | 492273.53 |
| VPS35L | Q7Z3J2 | 0 | 0 | 0 | 0 | 0 |
| VPS37A | Q8NEZ2-2 | 0 | 0 | 0 | 0 | 0 |
| VPS37B | Q9H9H4 | 0 | 0 | 81611.42 | 174261.68 | 0 |
| VPS37C | A5D8V6 | 0 | 0 | 0 | 0 | 0 |
| VPS39 | Q96JC1-2 | 0 | 0 | 0 | 0 | 0 |
| VPS41 | P49754-2 | 0 | 0 | 0 | 0 | 43922.84 |
| VPS45 | Q9NRW7 | 0 | 0 | 124273.5 | 101811.78 | 0 |
| VPS4A | Q9UN37 | 142848.11 | 0 | 120127.37 | 54252.74 | 59581.254 |
| VPS4B | O75351 | 221404.94 | 0 | 258314.42 | 204571.75 | 87881.79 |
| VPS50 | Q96JG6 | 0 | 0 | 0 | 0 | 0 |
| VPS50 | Q96JG6-3 | 0 | 0 | 0 | 0 | 0 |
| VPS51 | Q9UID3 | 0 | 0 | 0 | 0 | 0 |
| VPS52 | Q8N1B4 | 0 | 0 | 0 | 0 | 0 |
| VPS53 | Q5VIR6-4 | 0 | 0 | 0 | 0 | 0 |
| VRK1 | Q99986 | 192968.56 | 0 | 137630.67 | 0 | 0 |
| VSIG4 | Q9Y279-3 | 0 | 0 | 0 | 0 | 0 |
| VSIG8 | P0DPA2 | 0 | 0 | 0 | 0 | 0 |
| VTA1 | Q9NP79 | 774012.433 | 407599.9 | 715452.1 | 430006.94 | 176499.28 |
| VTI1A | Q96AJ9-1 | 0 | 0 | 0 | 0 | 0 |
| VTI1B | Q9UEU0-2 | 0 | 0 | 0 | 0 | 0 |
| VTN | P04004 | 0 | 420231.3 | 228688.4 | 227873.88 | 79463.44 |
| VWA1 | Q6PCB0 | 0 | 69163.38 | 71190.08 | 87214.97 | 76852.13 |
| VWA2 | Q5GFL6-2 | 0 | 0 | 0 | 0 | 0 |
| VWA5A | O00534 | 0 | 0 | 122774.99 | 303995.62 | 264681.2 |
| VWA8 | A3KMH1-3 | 0 | 0 | 0 | 0 | 0 |
| VWF | P04275 | 0 | 20651.389 | 42039.04 | 30877.621 | 100835.107 |
| WAC | Q9BTA9-2 | 0 | 0 | 0 | 0 | 0 |
| WARS1 | P23381 | 364724.34 | 183534.73 | 294797.66 | 282544.38 | 289185.56 |
| WARS1 | P23381-2 | 0 | 0 | 0 | 0 | 0 |
| WARS2 | Q9UGM6 | 0 | 0 | 0 | 0 | 0 |
| WASF2 | Q9Y6W5 | 0 | 0 | 89082.79 | 204342.81 | 108043.78 |
| WASF2 | Q9Y6W5-2 | 17926.133 | 0 | 0 | 61359.867 | 61906.367 |
| WASH3P | C4AMC7 | 0 | 0 | 0 | 0 | 0 |
| WASHC1 | A8K0Z3 | 0 | 0 | 0 | 0 | 0 |
| WASHC2A | Q641Q2-2 | 0 | 0 | 82251.62 | 119892.266 | 122874.9 |
| WASHC2C | Q9Y4E1-1 | 0 | 0 | 84754.336 | 122376.805 | 127771.09 |
| WASHC4 | Q2M389-2 | 0 | 0 | 244438.89 | 0 | 0 |
| WASHC5 | Q12768 | 0 | 0 | 179585.8 | 163010.95 | 58372.645 |

| Gene | ID | s1_16 | s2_21 | s2_22 | s2_23 | s3_31 |
| --- | --- | --- | --- | --- | --- | --- |
| WASL | O00401 | 0 | 0 | 96767.92 | 221687.44 | 0 |
| WBP11 | Q9Y2W2 | 104867.34 | 0 | 0 | 0 | 0 |
| WBP2 | Q969T9-2 | 0 | 0 | 0 | 0 | 0 |
| WBP4 | O75554-2 | 0 | 0 | 0 | 0 | 0 |
| WDFY1 | Q8IWB7 | 0 | 0 | 95333.96 | 0 | 0 |
| WDHD1 | O75717-2 | 0 | 0 | 0 | 0 | 0 |
| WDHD1 | O75717 | 0 | 0 | 0 | 0 | 0 |
| WDR1 | O75083 | 740805.81 | 645268.95 | 735727.89 | 664405.77 | 360751.88 |
| WDR11 | Q9BZH6 | 0 | 0 | 0 | 0 | 0 |
| WDR12 | Q9GZL7 | 0 | 0 | 87049.93 | 0 | 0 |
| WDR13 | Q9H1Z4-2 | 0 | 0 | 0 | 0 | 0 |
| WDR18 | Q9BV38 | 142078.19 | 0 | 79280.06 | 108300.78 | 0 |
| WDR26 | Q9H7D7-2 | 0 | 0 | 0 | 0 | 0 |
| WDR27 | A2RRH5-4 | 0 | 0 | 0 | 0 | 0 |
| WDR3 | Q9UNX4 | 0 | 0 | 94011.16 | 0 | 0 |
| WDR33 | Q9C0J8 | 0 | 0 | 250829.23 | 0 | 286312.076 |
| WDR36 | Q8NI36 | 0 | 0 | 0 | 0 | 0 |
| WDR37 | Q9Y2I8-2 | 0 | 0 | 105584.61 | 0 | 0 |
| WDR4 | P57081-2 | 0 | 0 | 0 | 0 | 0 |
| WDR43 | Q15061 | 0 | 0 | 35852.67 | 0 | 0 |
| WDR44 | Q5JSH3-2 | 0 | 0 | 62835.66 | 165728.1 | 108132.36 |
| WDR45B | Q5MNZ6 | 0 | 0 | 0 | 0 | 0 |
| WDR46 | O15213 | 0 | 0 | 0 | 0 | 0 |
| WDR48 | Q8TAF3-4 | 0 | 0 | 0 | 0 | 0 |
| WDR5 | P61964 | 372930.19 | 243440.06 | 184057.6 | 235666.99 | 156709.809 |
| WDR6 | Q9NNW5 | 0 | 0 | 0 | 0 | 0 |
| WDR61 | Q9GZS3 | 891952.154 | 98519.4 | 483711.34 | 615763.79 | 350133.017 |
| WDR62 | O43379-4 | 0 | 0 | 0 | 0 | 0 |
| WDR70 | Q9NW82 | 70534.734 | 0 | 140989.47 | 97043.055 | 0 |
| WDR76 | Q9H967 | 0 | 0 | 0 | 0 | 0 |
| WDR77 | Q9BQA1 | 39096.33 | 162715.06 | 109300.836 | 0 | 0 |
| WDR82 | Q6UXN9 | 1212440.79 | 360921.487 | 458594.9 | 727540.36 | 536386.36 |
| WDR83OS | Q9Y284 | 0 | 0 | 0 | 0 | 633163.94 |
| WDR89 | Q96FK6 | 0 | 0 | 0 | 0 | 0 |
| WDR92 | Q96MX6-2 | 0 | 0 | 55933.312 | 0 | 0 |
| WFS1 | O76024 | 0 | 29765.807 | 33045.63 | 27494.98 | 24292.625 |
| WHAMM | Q8TF30 | 0 | 0 | 0 | 0 | 0 |
| WIPF1 | O43516-2 | 0 | 0 | 0 | 0 | 0 |
| WIPI1 | Q5MNZ9-2 | 0 | 0 | 0 | 0 | 0 |
| WIPI2 | Q9Y4P8-4 | 0 | 0 | 46975.453 | 114630.375 | 0 |
| WIPI2 | Q9Y4P8-2 | 0 | 0 | 0 | 0 | 0 |
| WIZ | O95785-3 | 0 | 0 | 0 | 0 | 0 |
| WLS | Q5T9L3-2 | 0 | 25292.607 | 37890.844 | 18030.738 | 0 |

| Gene | ID | s1_16 | s2_21 | s2_22 | s2_23 | s3_31 |
|---|---|---|---|---|---|---|
| WNK1 | Q9H4A3-5 | 0 | 0 | 56740.875 | 0 | 0 |
| WNK1 | Q9H4A3-2 | 0 | 0 | 0 | 0 | 0 |
| WRNIP1 | Q96S55-2 | 0 | 0 | 0 | 0 | 0 |
| WSCD1 | Q658N2 | 0 | 0 | 0 | 0 | 0 |
| WT1 | P19544-2 | 0 | 0 | 0 | 0 | 0 |
| WTAP | Q15007 | 188215.538 | 0 | 98413.13 | 0 | 0 |
| XAB2 | Q9HCS7 | 0 | 0 | 0 | 0 | 37550.11 |
| XIRP1 | Q702N8-2 | 0 | 0 | 0 | 99572.84 | 76550.69 |
| XIRP1 | Q702N8 | 0 | 0 | 0 | 57271.33 | 73832.7 |
| XIRP2 | A4UGR9-2 | 0 | 0 | 0 | 0 | 70703.3 |
| XP32 | Q5T750 | 0 | 0 | 0 | 0 | 0 |
| XPA | P23025 | 171748.83 | 0 | 80664.66 | 0 | 0 |
| XPNPEP1 | Q9NQW7-3 | 298395.1 | 118280.016 | 323813.12 | 492230.88 | 345740.16 |
| XPNPEP1 | Q9NQW7-2 | 0 | 0 | 0 | 0 | 0 |
| XPNPEP3 | Q9NQH7-2 | 0 | 0 | 139380.34 | 0 | 0 |
| XPO1 | O14980 | 765605.08 | 314041 | 575344.34 | 616771.84 | 428458.424 |
| XPO4 | Q9C0E2 | 0 | 0 | 0 | 0 | 0 |
| XPO5 | Q9HAV4 | 166798.64 | 0 | 81321.84 | 106967.88 | 83198.58 |
| XPO7 | Q9UIA9 | 189201.38 | 33126.652 | 170765.256 | 173423.89 | 244142.9 |
| XPOT | O43592 | 118179.97 | 0 | 72750.29 | 151363.7 | 0 |
| XRCC1 | P18887 | 205147.84 | 0 | 121317.484 | 0 | 0 |
| XRCC4 | Q13426-2 | 182774.58 | 0 | 101916.18 | 0 | 0 |
| XRCC5 | P13010 | 2423113.31 | 274527.16 | 1588425 | 1920519.603 | 1242563.874 |
| XRCC6 | P12956 | 3315301.643 | 835715.21 | 1716420.8 | 1598526.682 | 1012592.547 |
| XRN2 | Q9H0D6-2 | 0 | 140911.72 | 195343.03 | 132543.98 | 78677.56 |
| XRN2 | Q9H0D6 | 60752.727 | 0 | 0 | 41105.03 | 37461.46 |
| XXYLT1 | Q8NBI6 | 0 | 27744.967 | 38666.42 | 19833.344 | 0 |
| XYLB | O75191-2 | 0 | 0 | 0 | 0 | 0 |
| XYLT1 | Q86Y38 | 0 | 0 | 0 | 0 | 0 |
| YAP1 | P46937-2 | 216779.209 | 75961.49 | 102677.336 | 184664.825 | 48088.152 |
| YARS1 | P54577 | 170948.84 | 236626.11 | 181351.95 | 217725.08 | 161082.45 |
| YARS2 | Q9Y2Z4 | 120729.25 | 0 | 85913.04 | 0 | 0 |
| YBX1 | P67809 | 2424328.66 | 2557956 | 5225360.5 | 1483689.4 | 0 |
| YBX3 | P16989 | 0 | 672198.5 | 918387.1 | 689078.25 | 747227.44 |
| YBX3 | P16989-2 | 0 | 672198.5 | 918387.1 | 689078.25 | 747227.44 |
| YES1 | P07947 | 0 | 316633.1 | 391348.94 | 60687.527 | 0 |
| YIF1A | O95070 | 0 | 90989.83 | 146300.81 | 75924.03 | 48431.477 |
| YIF1B | Q5BJH7-2 | 0 | 0 | 0 | 0 | 0 |
| YIF1B | Q5BJH7-3 | 0 | 29150.254 | 32210.814 | 37283.773 | 0 |
| YIPF3 | Q9GZM5 | 0 | 43222.73 | 35973.426 | 40064.746 | 0 |
| YIPF5 | Q969M3-3 | 0 | 0 | 0 | 0 | 0 |
| YJU2 | Q9BW85 | 0 | 0 | 0 | 0 | 0 |
| YKT6 | O15498 | 178996.56 | 331567.22 | 135867.16 | 136813.52 | 69997.125 |

| Gene | ID | s1_16 | s2_21 | s2_22 | s2_23 | s3_31 |
| --- | --- | --- | --- | --- | --- | --- |
| YLPM1 | P49750-1 | 114100.543 | 83153.25 | 68819.055 | 65324.555 | 49393.05 |
| YME1L1 | Q96TA2-2 | 0 | 24531.02 | 0 | 50222.473 | 53525.67 |
| YOD1 | Q5VVQ6-2 | 0 | 0 | 66007.79 | 0 | 0 |
| YTHDC1 | Q96MU7-2 | 0 | 0 | 0 | 0 | 0 |
| YTHDF2 | Q9Y5A9 | 0 | 0 | 0 | 0 | 0 |
| YTHDF3 | Q7Z739 | 0 | 0 | 0 | 0 | 0 |
| YWHAB | P31946 | 3011927.8 | 1671887.5 | 2858836 | 1563150.9 | 905972.06 |
| YWHAB | P31946-2 | 391341.67 | 96361.266 | 72678.09 | 0 | 0 |
| YWHAE | P62258 | 8355295.61 | 4320974.06 | 7577820.079 | 3944765.38 | 3472126.02 |
| YWHAG | P61981 | 2456086.36 | 1904271.862 | 1959970 | 1930854.724 | 1549704.303 |
| YWHAH | Q04917 | 3207365.07 | 2134652.2 | 3943140.5 | 2051896.96 | 1187835.67 |
| YWHAQ | P27348 | 5292086.68 | 2606400.35 | 4392934.86 | 2850351.097 | 1810264.43 |
| YWHAZ | P63104 | 6252315.52 | 3572291.73 | 4438508.69 | 4236332.03 | 2690051.05 |
| YY1 | P25490 | 248376.86 | 0 | 207361.8 | 159264.58 | 0 |
| ZADH2 | Q8N4Q0 | 0 | 0 | 0 | 0 | 0 |
| ZBED6 | P86452 | 0 | 0 | 0 | 0 | 0 |
| ZBTB34 | Q8NCN2 | 0 | 0 | 0 | 0 | 0 |
| ZBTB47 | Q9UFB7-2 | 0 | 0 | 0 | 0 | 0 |
| ZBTB8OS | Q8IWT0-2 | 0 | 0 | 0 | 0 | 0 |
| ZC3H11A | O75152 | 0 | 0 | 0 | 0 | 0 |
| ZC3H13 | Q5T200 | 0 | 0 | 0 | 0 | 0 |
| ZC3H14 | Q6PJT7-2 | 0 | 0 | 0 | 0 | 0 |
| ZC3H14 | Q6PJT7-10 | 0 | 0 | 0 | 0 | 0 |
| ZC3H15 | Q8WU90 | 0 | 0 | 161375.94 | 124310.98 | 0 |
| ZC3H18 | Q86VM9 | 117721.98 | 0 | 150262.12 | 132495.89 | 90516.38 |
| ZC3H4 | Q9UPT8 | 37332.87 | 0 | 137891.97 | 0 | 0 |
| ZC3H7A | Q8IWR0 | 0 | 0 | 0 | 0 | 0 |
| ZC3H7B | Q9UGR2 | 0 | 0 | 0 | 0 | 0 |
| ZC3HAV1 | Q7Z2W4-2 | 0 | 0 | 0 | 0 | 0 |
| ZC3HAV1L | Q96H79 | 473919.38 | 1110176.1 | 305222.84 | 287417.94 | 303311 |
| ZC3HAV1L | Q96H79-2 | 0 | 0 | 0 | 0 | 0 |
| ZC3HC1 | Q86WB0 | 0 | 0 | 0 | 0 | 0 |
| ZCCHC3 | Q9NUD5 | 250616.47 | 258025.47 | 230754.64 | 288085.51 | 191919.25 |
| ZCCHC8 | Q6NZY4 | 0 | 0 | 86452.6 | 101876.02 | 78924.74 |
| ZCCHC8 | Q6NZY4-2 | 38421.08 | 0 | 0 | 0 | 0 |
| ZCRB1 | Q8TBF4 | 0 | 0 | 0 | 0 | 0 |
| ZDHHC13 | Q8IUH4 | 0 | 0 | 0 | 0 | 0 |
| ZDHHC17 | Q8IUH5-2 | 0 | 0 | 0 | 0 | 0 |
| ZDHHC20 | Q5W0Z9-3 | 0 | 0 | 0 | 0 | 0 |
| ZDHHC3 | Q9NYG2-2 | 0 | 0 | 0 | 0 | 0 |
| ZEB1 | P37275-2 | 0 | 0 | 0 | 0 | 0 |
| ZEB2 | O60315-2 | 0 | 0 | 0 | 0 | 0 |
| ZFAND1 | Q8TCF1-3 | 0 | 0 | 0 | 0 | 0 |

| Gene | ID | s1_16 | s2_21 | s2_22 | s2_23 | s3_31 |
|---|---|---|---|---|---|---|
| ZFHX2 | Q9C0A1 | 0 | 0 | 0 | 0 | 0 |
| ZFHX3 | Q15911-2 | 0 | 0 | 0 | 0 | 0 |
| ZFHX3 | Q15911 | 0 | 0 | 0 | 0 | 0 |
| ZFHX4 | Q86UP3-2 | 26806.732 | 0 | 71337.836 | 0 | 0 |
| ZFP36L1 | Q07352 | 0 | 0 | 0 | 0 | 0 |
| ZFP36L2 | P47974 | 0 | 0 | 0 | 0 | 0 |
| ZFP64 | Q9NTW7-3 | 0 | 0 | 0 | 0 | 0 |
| ZFPL1 | O95159 | 0 | 0 | 49629.895 | 35751.32 | 0 |
| ZFR | Q96KR1 | 71782.66 | 338357.4 | 181578.92 | 56344.63 | 54257.246 |
| ZFY | P08048-2 | 0 | 0 | 0 | 0 | 0 |
| ZFYVE16 | Q7Z3T8 | 0 | 0 | 60833 | 67346.12 | 67676.695 |
| ZFYVE19 | Q96K21 | 0 | 0 | 0 | 0 | 0 |
| ZFYVE21 | Q9BQ24-2 | 0 | 0 | 0 | 0 | 0 |
| ZGPAT | Q8N5A5-2 | 0 | 0 | 0 | 0 | 0 |
| ZHX1 | Q9UKY1 | 0 | 0 | 0 | 0 | 0 |
| ZKSCAN1 | P17029 | 0 | 0 | 0 | 0 | 0 |
| ZMAT2 | Q96NC0 | 0 | 0 | 0 | 0 | 0 |
| ZMIZ1 | Q9ULJ6 | 0 | 0 | 0 | 0 | 0 |
| ZMIZ2 | Q8NF64-2 | 0 | 0 | 0 | 0 | 0 |
| ZMPSTE24 | O75844 | 0 | 0 | 29944.213 | 26522.281 | 25733.275 |
| ZMYM2 | Q9UBW7 | 40883.05 | 0 | 0 | 0 | 0 |
| ZMYM3 | Q14202-2 | 0 | 0 | 0 | 0 | 0 |
| ZMYM4 | Q5VZL5-2 | 0 | 0 | 0 | 0 | 0 |
| ZMYM4 | Q5VZL5-4 | 38953.5 | 0 | 0 | 0 | 0 |
| ZMYND8 | Q9ULU4-11 | 459839.12 | 0 | 0 | 0 | 0 |
| ZNF143 | P52747-2 | 0 | 0 | 0 | 0 | 0 |
| ZNF148 | Q9UQR1 | 38722.4 | 0 | 0 | 0 | 0 |
| ZNF185 | O15231-3 | 44004.984 | 299561.39 | 255314.36 | 62576.39 | 0 |
| ZNF185 | O15231-4 | 52027.48 | 312471.465 | 270162.87 | 73984.62 | 0 |
| ZNF185 | O15231 | 49910.617 | 81227.234 | 91565.43 | 71835.61 | 0 |
| ZNF185 | O15231-2 | 0 | 0 | 0 | 0 | 0 |
| ZNF207 | O43670-2 | 589200.5 | 404993.12 | 269426.1 | 69331.02 | 22447.875 |
| ZNF22 | P17026 | 0 | 0 | 0 | 0 | 0 |
| ZNF24 | P17028 | 0 | 0 | 0 | 0 | 0 |
| ZNF280C | Q8ND82 | 0 | 0 | 0 | 0 | 0 |
| ZNF326 | Q5BKZ1 | 170061.977 | 72486.95 | 74643.664 | 0 | 0 |
| ZNF346 | Q9UL40-2 | 318065.84 | 0 | 65281.273 | 0 | 0 |
| ZNF362 | Q5T0B9 | 78272.836 | 0 | 0 | 0 | 0 |
| ZNF384 | Q8TF68-2 | 25104.697 | 0 | 0 | 36069.84 | 0 |
| ZNF423 | Q2M1K9-2 | 0 | 0 | 0 | 0 | 0 |
| ZNF428 | Q96B54 | 0 | 378273.38 | 304471.12 | 0 | 0 |
| ZNF462 | Q96JM2-3 | 46953.27 | 0 | 0 | 0 | 0 |
| ZNF503 | Q96F45-2 | 0 | 0 | 0 | 0 | 0 |

| Gene | ID | s1_16 | s2_21 | s2_22 | s2_23 | s3_31 |
|---|---|---|---|---|---|---|
| ZNF512 | Q96ME7-3 | 275533.46 | 106246.836 | 235191.744 | 65233.367 | 52268.953 |
| ZNF512B | Q96KM6 | 0 | 0 | 0 | 0 | 0 |
| ZNF516 | Q92618 | 0 | 0 | 0 | 0 | 0 |
| ZNF521 | Q96K83 | 47437.754 | 0 | 0 | 0 | 0 |
| ZNF532 | Q9HCE3 | 52009.41 | 0 | 0 | 0 | 0 |
| ZNF574 | Q6ZN55 | 0 | 0 | 0 | 0 | 0 |
| ZNF579 | Q8NAF0 | 0 | 0 | 0 | 0 | 0 |
| ZNF609 | O15014 | 0 | 0 | 0 | 0 | 0 |
| ZNF618 | Q5T7W0-2 | 0 | 0 | 0 | 0 | 0 |
| ZNF629 | Q9UEG4 | 0 | 0 | 0 | 0 | 0 |
| ZNF638 | Q14966-3 | 97966.59 | 0 | 0 | 0 | 0 |
| ZNF638 | Q14966 | 59652.695 | 0 | 0 | 89921.96 | 108990.125 |
| ZNF644 | Q9H582 | 0 | 0 | 0 | 0 | 0 |
| ZNF703 | Q9H7S9 | 0 | 0 | 0 | 0 | 0 |
| ZNF740 | Q8NDX6 | 0 | 0 | 0 | 0 | 0 |
| ZNF768 | Q9H5H4 | 0 | 0 | 0 | 0 | 0 |
| ZNF770 | Q6IQ21 | 0 | 0 | 0 | 0 | 0 |
| ZNF787 | Q6DD87 | 0 | 0 | 0 | 0 | 0 |
| ZNF830 | Q96NB3 | 0 | 0 | 0 | 0 | 0 |
| ZPR1 | O75312 | 0 | 0 | 77826.836 | 0 | 0 |
| ZRANB2 | O95218-2 | 0 | 0 | 0 | 0 | 0 |
| ZSCAN18 | Q8TBC5-2 | 0 | 0 | 0 | 0 | 0 |
| ZSCAN23 | Q3MJ62 | 0 | 0 | 0 | 0 | 0 |
| ZW10 | O43264-2 | 183649.45 | 26953.13 | 144368.61 | 196569.924 | 149052.024 |
| ZYX | Q15942 | 81621.59 | 335117.06 | 620890 | 133394.47 | 40801.668 |
| ZZEF1 | O43149 | 0 | 0 | 0 | 0 | 0 |
| ZZEF1 | O43149-3 | 0 | 0 | 0 | 0 | 0 |

| Gene | ID | s3_32 | s3_33 | s4_41 | s4_42 | s4_43 |
|---|---|---|---|---|---|---|
| A1BG | P04217 | 410156.5 | 0 | 232923.25 | 513003.78 | 225662.28 |
| A1BG | P04217-2 | 0 | 0 | 0 | 0 | 0 |
| A2M | P01023 | 1083150.81 | 478160.42 | 1562204.626 | 1189487.3 | 1287594.314 |
| A2ML1 | A8K2U0 | 0 | 0 | 0 | 0 | 0 |
| AAAS | Q9NRG9-2 | 0 | 0 | 0 | 0 | 0 |
| AAAS | Q9NRG9 | 0 | 22200.865 | 0 | 0 | 0 |
| AADACL4 | Q5VUY2 | 0 | 0 | 0 | 0 | 0 |
| AAGAB | Q6PD74 | 0 | 0 | 0 | 0 | 0 |
| AAK1 | Q2M2I8-2 | 0 | 0 | 0 | 0 | 0 |
| AAMDC | Q9H7C9 | 0 | 0 | 0 | 0 | 0 |
| AAMDC | Q9H7C9-2 | 0 | 0 | 0 | 0 | 0 |
| AAMP | Q13685 | 0 | 0 | 0 | 0 | 78032.555 |
| AAR2 | Q9Y312 | 0 | 0 | 0 | 0 | 0 |
| AARS1 | P49588 | 261135.03 | 357001.84 | 225027.4 | 273675.97 | 264564 |
| AARS1 | P49588-2 | 0 | 26094.377 | 0 | 0 | 0 |
| AARS2 | Q5JTZ9 | 0 | 0 | 0 | 0 | 0 |
| AARSD1 | Q9BTE6-3 | 314184.97 | 0 | 0 | 435059.88 | 233549.31 |
| AASDHPPT | Q9NRN7 | 158877.55 | 0 | 218523.1 | 0 | 196265.84 |
| AASS | Q9UDR5 | 179042.89 | 0 | 0 | 0 | 123410.92 |
| AATF | Q9NY61 | 0 | 0 | 0 | 0 | 0 |
| ABAT | P80404 | 139399.52 | 289668.5 | 0 | 0 | 0 |
| ABCA8 | O94911-3 | 0 | 0 | 0 | 0 | 0 |
| ABCB6 | Q9NP58-4 | 0 | 30038.506 | 30479.479 | 29742.533 | 0 |
| ABCB7 | O75027-2 | 0 | 25255.762 | 0 | 0 | 0 |
| ABCB8 | Q9NUT2-2 | 0 | 12521.125 | 0 | 0 | 0 |
| ABCC1 | P33527-2 | 0 | 0 | 0 | 0 | 0 |
| ABCC9 | O60706-2 | 0 | 0 | 0 | 0 | 0 |
| ABCD1 | P33897 | 0 | 22600.701 | 0 | 0 | 0 |
| ABCD3 | P28288 | 0 | 0 | 0 | 0 | 0 |
| ABCE1 | P61221 | 462051.4 | 322100.885 | 538309.28 | 56640.805 | 548437.945 |
| ABCF1 | Q8NE71-2 | 85849.01 | 0 | 86675.336 | 0 | 136721.78 |
| ABCF2 | Q9UG63-2 | 0 | 0 | 0 | 0 | 0 |
| ABCF3 | Q9NUQ8 | 98289.055 | 0 | 110587.984 | 0 | 146784.3 |
| ABCF3 | Q9NUQ8-2 | 0 | 0 | 0 | 0 | 0 |
| ABHD10 | Q9NUJ1 | 235540.69 | 404064.3 | 231275.23 | 294135.25 | 182682.83 |
| ABHD10 | Q9NUJ1-3 | 0 | 0 | 0 | 0 | 0 |
| ABHD11 | Q8NFV4-4 | 68504.97 | 0 | 0 | 0 | 72330.33 |
| ABHD12 | Q8N2K0-2 | 0 | 0 | 0 | 0 | 0 |
| ABHD14B | Q96IU4 | 162443.92 | 0 | 164001.83 | 264812.47 | 112812.414 |
| ABHD16A | O95870-2 | 0 | 0 | 0 | 0 | 0 |
| ABI1 | Q8IZP0-10 | 0 | 0 | 0 | 0 | 0 |
| ABI1 | Q8IZP0-11 | 0 | 0 | 0 | 0 | 0 |
| ABI2 | Q9NYB9-2 | 0 | 0 | 0 | 0 | 0 |

| Gene | ID | s3_32 | s3_33 | s4_41 | s4_42 | s4_43 |
| --- | --- | --- | --- | --- | --- | --- |
| ABI3BP | Q7Z7G0 | 312448.03 | 109003.984 | 336247.84 | 307624.255 | 450391.305 |
| ABLIM1 | O14639-2 | 0 | 0 | 0 | 0 | 0 |
| ABLIM2 | Q6H8Q1-9 | 0 | 0 | 0 | 0 | 0 |
| ABLIM2 | Q6H8Q1-2 | 0 | 0 | 0 | 0 | 0 |
| ABLIM3 | O94929-2 | 0 | 0 | 0 | 0 | 0 |
| ABLIM3 | O94929 | 51137.258 | 52476.71 | 0 | 0 | 0 |
| ABR | Q12979-2 | 0 | 0 | 0 | 0 | 0 |
| ABRA | Q8N0Z2 | 0 | 0 | 0 | 0 | 0 |
| ABRACL | Q9P1F3 | 0 | 0 | 0 | 0 | 53787.613 |
| ABRAXAS2 | Q15018 | 0 | 0 | 0 | 0 | 0 |
| ACAA1 | P09110 | 0 | 0 | 0 | 0 | 0 |
| ACAA1 | P09110-2 | 0 | 0 | 0 | 0 | 0 |
| ACAA2 | P42765 | 536752.2 | 508787.085 | 644093.99 | 674254 | 621007.89 |
| ACACA | Q13085-2 | 0 | 0 | 0 | 0 | 0 |
| ACACA | Q13085 | 0 | 0 | 0 | 0 | 0 |
| ACACB | O00763-2 | 0 | 0 | 0 | 0 | 0 |
| ACAD8 | Q9UKU7 | 102124.2 | 0 | 0 | 0 | 111849.805 |
| ACAD8 | Q9UKU7-3 | 0 | 0 | 0 | 0 | 0 |
| ACAD9 | Q9H845 | 0 | 25822.883 | 0 | 0 | 0 |
| ACADM | P11310-2 | 428570.12 | 44704.047 | 678869.241 | 674042.1 | 437515.596 |
| ACADS | P16219 | 0 | 0 | 0 | 0 | 140424.7 |
| ACADSB | P45954-2 | 81149.13 | 0 | 130899.42 | 0 | 122436.58 |
| ACADVL | P49748-3 | 217728.25 | 346509.7 | 235322.19 | 114625.92 | 196325.81 |
| ACAN | P16112-2 | 249456.37 | 4468732.2 | 336949.2 | 545440.11 | 366219.69 |
| ACAN | P16112 | 118950.45 | 3552656.8 | 168884.92 | 201475.73 | 151749.72 |
| ACAP2 | Q15057 | 67341.06 | 0 | 0 | 0 | 0 |
| ACAT1 | P24752 | 450617.53 | 904457.44 | 538353.44 | 698242.6 | 456248.72 |
| ACAT1 | P24752-2 | 0 | 0 | 0 | 0 | 0 |
| ACAT2 | Q9BWD1 | 429090.1 | 519128.94 | 389480.88 | 310616.7 | 430339.03 |
| ACBD3 | Q9H3P7 | 101116.94 | 0 | 0 | 0 | 138118.98 |
| ACHE | P22303 | 0 | 0 | 0 | 0 | 0 |
| ACIN1 | Q9UKV3 | 90471.76 | 511523.146 | 126364.94 | 0 | 96412.87 |
| ACLY | P53396-2 | 411676.22 | 775494.69 | 287257.66 | 0 | 234278 |
| ACO1 | P21399 | 390099.7 | 290550.146 | 563925.1 | 469265.44 | 524456.06 |
| ACO2 | Q99798 | 551244.2 | 1216963 | 878329.2 | 1104531.6 | 478775.84 |
| ACOT1 | Q86TX2 | 155963.27 | 0 | 232929.3 | 223464.75 | 144697.89 |
| ACOT13 | Q9NPJ3-2 | 96236.25 | 0 | 130510.92 | 0 | 124005.66 |
| ACOT2 | P49753 | 155963.27 | 0 | 239414.44 | 223464.75 | 144697.89 |
| ACOT7 | O00154-4 | 157174.2 | 508278.44 | 149136.97 | 0 | 151346.2 |
| ACOT9 | Q9Y305-2 | 258947.66 | 96522.76 | 433020.78 | 350738.78 | 197982.34 |
| ACOX1 | Q15067 | 42149.31 | 0 | 0 | 0 | 0 |
| ACOX3 | O15254-2 | 0 | 0 | 0 | 0 | 0 |
| ACP1 | P24666 | 95356.56 | 0 | 119395.89 | 0 | 317619.78 |

| Gene | ID | s3_32 | s3_33 | s4_41 | s4_42 | s4_43 |
|---|---|---|---|---|---|---|
| ACP1 | P24666-2 | 95826.98 | 0 | 119984.9 | 0 | 318453.16 |
| ACP2 | P11117 | 0 | 0 | 0 | 0 | 0 |
| ACP3 | P15309-2 | 0 | 0 | 0 | 0 | 0 |
| ACSF2 | Q96CM8-2 | 119011.96 | 227550.44 | 169632.84 | 0 | 109781.59 |
| ACSF3 | Q4G176 | 0 | 0 | 0 | 0 | 0 |
| ACSL1 | P33121 | 0 | 0 | 0 | 0 | 25133.059 |
| ACSL3 | O95573 | 123372.96 | 35489.54 | 0 | 0 | 0 |
| ACSS1 | Q9NUB1-2 | 147873.47 | 0 | 0 | 0 | 0 |
| ACSS2 | Q9NR19-2 | 0 | 0 | 0 | 0 | 0 |
| ACSS3 | Q9H6R3 | 0 | 0 | 0 | 0 | 0 |
| ACTA1 | P68133 | 55843467.23 | 75112987.85 | 93430369.2 | 123722224 | 94331046 |
| ACTA2 | P62736 | 87761623.5 | 108926752.8 | 122985254 | 159415675 | 124180481 |
| ACTB | P60709 | 155090315.2 | 314597299.2 | 77644516.6 | 76123058.6 | 132032835.8 |
| ACTBL2 | Q562R1 | 17041028.8 | 68302785.5 | 19540614.8 | 44162095.16 | 7191969.25 |
| ACTC1 | P68032 | 86383958.5 | 110842628.9 | 124396855.4 | 160716007.6 | 121171302.3 |
| ACTG1 | P63261 | 154757711.2 | 312284058.6 | 77620386.6 | 74008566 | 130129726.8 |
| ACTG2 | P63267 | 87972574 | 106668045.9 | 124941326.1 | 155701498.1 | 123266286.8 |
| ACTG2 | P63267-2 | 5022141 | 3394762 | 10679314 | 10471438 | 7985849 |
| ACTL6A | O96019 | 155038.77 | 510646.18 | 225166.61 | 0 | 153297.72 |
| ACTN1 | P12814 | 4716200.36 | 4318242.27 | 6191003.62 | 5326450.72 | 5398872.37 |
| ACTN1 | P12814-2 | 4708919.16 | 4325045.03 | 6301308.92 | 5424575.02 | 5315875.77 |
| ACTN2 | P35609 | 6095603.86 | 4201224.54 | 10307595.06 | 8581131.56 | 7702637.61 |
| ACTN2 | P35609-2 | 6133349.9 | 4248566.32 | 10392947.23 | 8781969.75 | 7594703.02 |
| ACTN3 | Q08043 | 1665276.87 | 1701383.98 | 2930655.37 | 2158951.32 | 1901031.46 |
| ACTN4 | O43707 | 3191791.45 | 3237126 | 3960217.59 | 3457179.88 | 3360421.8 |
| ACTR10 | Q9NZ32 | 210627.44 | 0 | 223762.64 | 0 | 212175.28 |
| ACTR1A | P61163 | 553902.4 | 996771.69 | 514338.97 | 460863.22 | 421169.615 |
| ACTR1B | P42025 | 436948.84 | 652368.1 | 476986.88 | 450992.78 | 452497.25 |
| ACTR2 | P61160-2 | 497965.8 | 506208.03 | 468536.53 | 346311.94 | 423302.78 |
| ACTR2 | P61160 | 0 | 0 | 0 | 0 | 0 |
| ACTR3 | P61158 | 876848.3 | 873499.45 | 595468.58 | 608535.23 | 900643.96 |
| ACTR6 | Q9GZN1-2 | 0 | 0 | 0 | 0 | 0 |
| ACY1 | Q03154 | 0 | 0 | 0 | 0 | 0 |
| ACY1 | Q03154-3 | 0 | 0 | 0 | 0 | 0 |
| ACYP1 | P07311 | 0 | 0 | 0 | 0 | 0 |
| ACYP2 | P14621 | 0 | 0 | 0 | 0 | 0 |
| ADAM10 | O14672 | 0 | 0 | 0 | 0 | 0 |
| ADAM22 | Q9P0K1-2 | 0 | 0 | 0 | 0 | 0 |
| ADAM9 | Q13443-2 | 0 | 0 | 0 | 0 | 0 |
| ADAMTSL1 | Q8N6G6 | 0 | 33855.848 | 0 | 0 | 0 |
| ADAMTSL4 | Q6UY14-2 | 0 | 0 | 0 | 0 | 0 |
| ADAR | P55265-4 | 0 | 61304.676 | 0 | 0 | 0 |
| ADAR | P55265-2 | 0 | 0 | 0 | 0 | 0 |

| Gene | ID | s3_32 | s3_33 | s4_41 | s4_42 | s4_43 |
|---|---|---|---|---|---|---|
| ADCY2 | Q08462-2 | 0 | 0 | 0 | 0 | 0 |
| ADCY6 | O43306-2 | 0 | 0 | 0 | 0 | 0 |
| ADD1 | P35611-3 | 212916.81 | 434042.06 | 205127.53 | 0 | 197532.77 |
| ADD1 | P35611-2 | 0 | 65598.414 | 0 | 50353.547 | 50119.465 |
| ADD2 | P35612 | 0 | 0 | 0 | 0 | 0 |
| ADD2 | P35612-2 | 0 | 0 | 0 | 0 | 0 |
| ADD3 | Q9UEY8-2 | 430058.83 | 763224.573 | 452188.92 | 97288.03 | 422985.78 |
| ADGRA2 | Q96PE1-2 | 0 | 0 | 0 | 0 | 0 |
| ADGRB2 | O60241-2 | 0 | 0 | 0 | 0 | 0 |
| ADGRE5 | P48960-2 | 76491.47 | 41526.223 | 47729.414 | 44388.332 | 115260.394 |
| ADGRG2 | Q8IZP9-10 | 0 | 0 | 0 | 0 | 0 |
| ADGRL1 | O94910-2 | 0 | 0 | 0 | 0 | 0 |
| ADGRL2 | O95490-2 | 114446.664 | 44588.953 | 0 | 0 | 0 |
| ADGRL3 | Q9HAR2-2 | 0 | 0 | 0 | 0 | 0 |
| ADH1 | P00330 | 803043.223 | 2738609.626 | 1413624.56 | 3587093.63 | 595575.35 |
| ADH1B | P00325 | 0 | 0 | 0 | 0 | 0 |
| ADH5 | P11766 | 380798.94 | 1093731.9 | 264899.78 | 254501.23 | 296241.78 |
| ADHFE1 | Q8IWW8 | 0 | 0 | 0 | 0 | 0 |
| ADI1 | Q9BV57 | 0 | 0 | 124431.09 | 0 | 91547.36 |
| ADIPOQ | Q15848 | 0 | 0 | 0 | 0 | 0 |
| ADIRF | Q15847 | 0 | 0 | 0 | 0 | 0 |
| ADK | P55263-2 | 166241.86 | 0 | 439426.9 | 285207.78 | 343245.8 |
| ADNP | Q9H2P0 | 0 | 57230.004 | 0 | 0 | 0 |
| ADPGK | Q9BRR6-2 | 126851.414 | 0 | 0 | 0 | 0 |
| ADPRHL1 | Q8NDY3 | 200978.89 | 0 | 859294.56 | 302541.66 | 570480.6 |
| ADPRHL1 | Q8NDY3-2 | 0 | 0 | 78617.4 | 76207.96 | 85103.29 |
| ADPRM | Q3LIE5-3 | 0 | 0 | 0 | 0 | 0 |
| ADPRS | Q9NX46 | 96498.48 | 0 | 137788.92 | 221015.78 | 127592.516 |
| ADRM1 | Q16186 | 209680.67 | 0 | 0 | 0 | 0 |
| ADSL | P30566 | 173608.12 | 505166.72 | 416677.6 | 292611.03 | 495053.3 |
| ADSS1 | Q8N142 | 105362.164 | 0 | 346046.22 | 363872.3 | 260479.58 |
| ADSS1 | Q8N142-2 | 0 | 0 | 0 | 0 | 0 |
| ADSS2 | P30520 | 104924.28 | 0 | 0 | 0 | 0 |
| AEBP1 | Q8IUX7 | 117575.71 | 592527 | 137364.66 | 197989.52 | 134677.16 |
| AEBP1 | Q8IUX7-2 | 0 | 0 | 0 | 0 | 0 |
| AFAP1 | Q8N556-2 | 0 | 0 | 0 | 0 | 0 |
| AFAP1L1 | Q8TED9-2 | 0 | 37725.652 | 53138.906 | 0 | 0 |
| AFAP1L2 | Q8N4X5-2 | 0 | 0 | 0 | 0 | 0 |
| AFDN | P55196-1 | 84058.625 | 0 | 0 | 0 | 0 |
| AFG3L2 | Q9Y4W6 | 51825.21 | 51708.06 | 52587.65 | 38272.99 | 50929.05 |
| AFM | P43652 | 0 | 0 | 0 | 0 | 0 |
| AFP | P02771 | 9146495.046 | 3545317.684 | 6878425.042 | 4227132.843 | 7124097.71 |
| AGA | P20933 | 0 | 0 | 0 | 0 | 0 |

| Gene | ID | s3_32 | s3_33 | s4_41 | s4_42 | s4_43 |
|---|---|---|---|---|---|---|
| AGAP1 | Q9UPQ3-2 | 0 | 0 | 0 | 0 | 0 |
| AGAP3 | Q96P47-2 | 0 | 0 | 0 | 0 | 0 |
| AGFG1 | P52594-2 | 32531.832 | 78381.336 | 0 | 62014.184 | 64151.996 |
| AGK | Q53H12 | 109422.473 | 111944.667 | 82004.16 | 69276.984 | 83088.664 |
| AGL | P35573 | 386186.307 | 212151.316 | 770354.75 | 478093.27 | 644662.346 |
| AGMAT | Q9BSE5 | 0 | 0 | 0 | 0 | 0 |
| AGO1 | Q9UL18 | 0 | 0 | 0 | 0 | 0 |
| AGO2 | Q9UKV8-2 | 73107.26 | 38662.21 | 114481.305 | 40797.027 | 124638.98 |
| AGPAT1 | Q99943 | 0 | 27974.504 | 0 | 0 | 0 |
| AGPAT3 | Q9NRZ7-2 | 0 | 0 | 0 | 0 | 0 |
| AGPAT4 | Q9NRZ5 | 0 | 0 | 0 | 0 | 0 |
| AGPAT5 | Q9NUQ2 | 43310.074 | 0 | 74352 | 54968.883 | 0 |
| AGPS | O00116 | 78721.47 | 0 | 0 | 0 | 0 |
| AGR2 | O95994 | 0 | 383555 | 0 | 0 | 0 |
| AGRN | O00468-3 | 103189.58 | 0 | 100421.19 | 0 | 46807.656 |
| AGRN | O00468-6 | 74836.17 | 77523.016 | 84189.8 | 78374.46 | 110926.38 |
| AGRN | O00468-2 | 0 | 0 | 0 | 0 | 0 |
| AGT | P01019 | 653228.94 | 191525.52 | 602909.7 | 637117.2 | 355423.62 |
| AGTRAP | Q6RW13-2 | 0 | 0 | 0 | 0 | 0 |
| AHCTF1 | Q8WYP5-2 | 33664.836 | 32442.549 | 0 | 0 | 0 |
| AHCY | P23526 | 0 | 340886.6 | 0 | 0 | 1091044.8 |
| AHCYL1 | O43865 | 0 | 0 | 0 | 0 | 116528.25 |
| AHCYL1 | O43865-2 | 0 | 0 | 0 | 0 | 0 |
| AHCYL2 | Q96HN2-2 | 0 | 0 | 0 | 0 | 0 |
| AHDC1 | Q5TGY3 | 0 | 0 | 0 | 0 | 0 |
| AHNAK | Q09666 | 992547.31 | 1083565.654 | 1017500.28 | 1025570.66 | 902958.9 |
| AHNAK2 | Q8IVF2-3 | 109723.56 | 39965.066 | 49736.277 | 38474.066 | 77583.19 |
| AHR | P35869 | 0 | 0 | 0 | 0 | 0 |
| AHSA1 | O95433 | 560668.1 | 734877.3 | 497988.7 | 456824.5 | 416310.84 |
| AHSA1 | O95433-2 | 0 | 0 | 0 | 0 | 0 |
| AHSG | P02765 | 1140525.5 | 1620407.2 | 786123.916 | 1362072.925 | 805571.1 |
| AIDA | Q96BJ3 | 0 | 0 | 0 | 0 | 112447.19 |
| AIF1 | P55008-2 | 0 | 0 | 0 | 0 | 0 |
| AIF1L | Q9BQI0-2 | 0 | 0 | 0 | 0 | 0 |
| AIFM1 | O95831-3 | 115751.59 | 251873.16 | 136096.52 | 0 | 0 |
| AIFM1 | O95831 | 65737.9 | 57279.77 | 67313.41 | 55815.664 | 56866.69 |
| AIMP1 | Q12904-2 | 190375.78 | 369978.7 | 158094.55 | 269989.9 | 0 |
| AIMP2 | Q13155 | 152330.75 | 0 | 196310.7 | 0 | 113454.805 |
| AIP | O00170 | 0 | 173024.62 | 0 | 0 | 140604.72 |
| AK1 | P00568 | 2742839.2 | 759743 | 6977301.204 | 11286608.6 | 8213905.72 |
| AK2 | P54819-2 | 292123.6 | 525883.788 | 284926.2 | 390715.28 | 272375.88 |
| AK3 | Q9UIJ7 | 162135 | 0 | 0 | 0 | 188148.98 |
| AK3 | Q9UIJ7-2 | 0 | 0 | 0 | 0 | 0 |

| Gene | ID | s3_32 | s3_33 | s4_41 | s4_42 | s4_43 |
| --- | --- | --- | --- | --- | --- | --- |
| AKAP1 | Q92667 | 0 | 0 | 55290.793 | 48745.914 | 57885.734 |
| AKAP10 | O43572 | 0 | 0 | 0 | 0 | 0 |
| AKAP12 | Q02952 | 1002251.135 | 1260998.74 | 798257.47 | 1018605.9 | 756630.97 |
| AKAP12 | Q02952-2 | 0 | 25205.062 | 0 | 0 | 0 |
| AKAP13 | Q12802-2 | 0 | 0 | 0 | 0 | 0 |
| AKAP17A | Q02040-2 | 0 | 0 | 0 | 0 | 0 |
| AKAP2 | Q9Y2D5-6 | 213908.89 | 342020.56 | 250183.4 | 442051.6 | 190886.2 |
| AKAP2 | Q9Y2D5-4 | 60115.727 | 70788.69 | 78309.484 | 107041.96 | 89389.516 |
| AKAP6 | Q13023 | 0 | 0 | 0 | 55171.434 | 56250.88 |
| AKAP8 | O43823 | 0 | 0 | 0 | 0 | 0 |
| AKAP8L | Q9ULX6 | 0 | 0 | 0 | 0 | 0 |
| AKAP9 | Q99996-1 | 0 | 39504.543 | 39865.855 | 46250.246 | 48859.297 |
| AKAP9 | Q99996-3 | 33373.4 | 33679.566 | 0 | 0 | 0 |
| AKR1A1 | P14550 | 312735.6 | 865958.3 | 360687.7 | 586814.25 | 264367.7 |
| AKR1B1 | P15121 | 520324.5 | 1114505 | 801279.9 | 697854.9 | 625041.44 |
| AKR1B15 | C9JRZ8-2 | 0 | 0 | 0 | 0 | 0 |
| AKR1C1 | Q04828 | 0 | 0 | 0 | 0 | 89754 |
| AKR1C2 | P52895 | 0 | 0 | 139186.95 | 0 | 94562.81 |
| AKR1C3 | P42330 | 0 | 0 | 0 | 0 | 0 |
| AKR7A2 | O43488 | 0 | 529144.2 | 0 | 246520.03 | 135409.16 |
| AKT1 | P31749 | 83503.96 | 0 | 158768.95 | 0 | 109272.48 |
| AKT1 | P31749-2 | 0 | 0 | 0 | 0 | 0 |
| AKT1S1 | Q96B36-3 | 0 | 0 | 0 | 0 | 0 |
| AKT2 | P31751 | 0 | 0 | 173719.47 | 0 | 0 |
| AKT3 | Q9Y243-2 | 0 | 0 | 0 | 0 | 0 |
| ALAD | P13716 | 0 | 0 | 0 | 0 | 0 |
| ALB | P02768 | 48986731.66 | 18406444.56 | 65252275.5 | 105294188.9 | 53412312.03 |
| ALB | P02769 | 618785.44 | 2425569.062 | 739890.3 | 2181228.65 | 696210.467 |
| ALCAM | Q13740-2 | 274447 | 184867.89 | 0 | 0 | 130610.46 |
| ALDH16A1 | Q8IZ83-3 | 0 | 0 | 0 | 0 | 0 |
| ALDH18A1 | P54886 | 214628.22 | 516655.2 | 233931.64 | 117687.086 | 189153.27 |
| ALDH18A1 | P54886-2 | 0 | 68680.34 | 0 | 0 | 0 |
| ALDH1A1 | P00352 | 387373.22 | 703797.94 | 507650.25 | 635628.25 | 423551.97 |
| ALDH1A2 | O94788 | 0 | 0 | 340930.16 | 384976.03 | 227524.48 |
| ALDH1A2 | O94788-2 | 0 | 0 | 0 | 0 | 0 |
| ALDH1A3 | P47895 | 0 | 0 | 0 | 0 | 109703.16 |
| ALDH1B1 | P30837 | 193794.7 | 409707.2 | 270332.28 | 236935.06 | 181227.81 |
| ALDH1L1 | O75891-3 | 0 | 0 | 0 | 0 | 0 |
| ALDH1L2 | Q3SY69 | 80028.734 | 0 | 91387.85 | 0 | 69380.516 |
| ALDH2 | P05091 | 183575.19 | 489272.074 | 240580.02 | 319300.34 | 170298.61 |
| ALDH2 | P05091-2 | 0 | 0 | 0 | 0 | 0 |
| ALDH3A2 | P51648-2 | 0 | 0 | 0 | 0 | 0 |
| ALDH4A1 | P30038 | 166544.84 | 0 | 221875.72 | 0 | 158305.48 |

| Gene | ID | s3_32 | s3_33 | s4_41 | s4_42 | s4_43 |
|---|---|---|---|---|---|---|
| ALDH4A1 | P30038-2 | 0 | 0 | 0 | 0 | 0 |
| ALDH5A1 | P51649 | 0 | 0 | 0 | 0 | 0 |
| ALDH5A1 | P51649-2 | 0 | 0 | 0 | 0 | 0 |
| ALDH6A1 | Q02252-2 | 111448.41 | 0 | 0 | 0 | 111762.58 |
| ALDH7A1 | P49419-2 | 362543.34 | 492597.8 | 213676.36 | 301942.8 | 347998.1 |
| ALDH9A1 | P49189 | 268818.78 | 589196.25 | 313297 | 0 | 287167.56 |
| ALDH9A1 | P49189-2 | 0 | 0 | 0 | 0 | 0 |
| ALDOA | P00883 | 4639331.21 | 11554725.06 | 15871546.62 | 17286537.34 | 8321063.25 |
| ALDOA | P04075 | 5849267.5 | 13439743 | 19971946.37 | 21460251.07 | 11102770 |
| ALDOA | P04075-2 | 5999317.81 | 13568925.98 | 20175586.42 | 21573361.92 | 11298363.67 |
| ALDOB | P05062 | 0 | 0 | 0 | 0 | 0 |
| ALDOC | P09972 | 1598172.4 | 3165263.5 | 5532946.54 | 8151251 | 2152389.5 |
| ALG1 | Q9BT22 | 0 | 0 | 0 | 0 | 0 |
| ALG11 | Q2TAA5 | 0 | 27337.207 | 0 | 0 | 0 |
| ALG12 | Q9BV10 | 0 | 0 | 23975.957 | 0 | 0 |
| ALG2 | Q9H553 | 0 | 22197.924 | 0 | 0 | 0 |
| ALG3 | Q92685-2 | 0 | 0 | 0 | 0 | 0 |
| ALG6 | Q9Y672 | 0 | 0 | 0 | 0 | 0 |
| ALG9 | Q9H6U8-2 | 0 | 0 | 0 | 0 | 0 |
| ALG9 | Q9H6U8-3 | 0 | 0 | 0 | 0 | 0 |
| ALKBH4 | Q9NXW9 | 0 | 0 | 0 | 0 | 0 |
| ALKBH5 | Q6P6C2-1 | 0 | 0 | 0 | 0 | 0 |
| ALOX12B | O75342 | 0 | 0 | 0 | 0 | 0 |
| ALPK3 | Q96L96 | 0 | 0 | 0 | 0 | 0 |
| ALPL | P05186 | 0 | 0 | 0 | 0 | 0 |
| ALPL | P05186-2 | 0 | 0 | 0 | 0 | 0 |
| ALS2 | Q96Q42 | 0 | 0 | 0 | 0 | 0 |
| ALX4 | Q9H161 | 0 | 0 | 0 | 0 | 0 |
| ALYREF | Q86V81 | 188260.03 | 879400.4 | 248731.45 | 366978.4 | 148912.11 |
| AMBP | P02760 | 457130.12 | 21794.406 | 605034 | 867065.94 | 252771.95 |
| AMFR | Q9UKV5 | 0 | 0 | 0 | 0 | 0 |
| AMPD1 | P23109-2 | 0 | 0 | 217011.38 | 123586.914 | 90293.484 |
| AMPD2 | Q01433 | 0 | 0 | 0 | 0 | 0 |
| AMPH | P49418-2 | 0 | 0 | 0 | 0 | 0 |
| ANAPC1 | Q9H1A4 | 0 | 0 | 0 | 0 | 0 |
| ANAPC16 | Q96DE5 | 0 | 0 | 0 | 0 | 0 |
| ANAPC2 | Q9UJX6-2 | 0 | 0 | 0 | 0 | 0 |
| ANAPC4 | Q9UJX5-2 | 0 | 0 | 0 | 0 | 0 |
| ANAPC5 | Q9UJX4-3 | 0 | 0 | 0 | 0 | 0 |
| ANAPC7 | Q9UJX3-2 | 0 | 0 | 0 | 0 | 0 |
| ANG | P03950 | 0 | 0 | 0 | 0 | 0 |
| ANGPTL2 | Q9UKU9 | 0 | 40942.258 | 0 | 0 | 55796.9 |
| ANGPTL6 | Q8NI99 | 0 | 42812.5 | 0 | 0 | 0 |

| Gene | ID | s3_32 | s3_33 | s4_41 | s4_42 | s4_43 |
| --- | --- | --- | --- | --- | --- | --- |
| ANGPTL7 | O43827 | 0 | 0 | 0 | 0 | 0 |
| ANK1 | P16157-17 | 0 | 0 | 41056.92 | 70350.19 | 0 |
| ANK1 | P16157-3 | 0 | 0 | 41769.82 | 83936.9945 | 32207.643 |
| ANK2 | Q01484 | 252785.13 | 32033.182 | 311211.755 | 43548.03 | 182420.727 |
| ANK2 | Q01484-7 | 172059.758 | 60312.055 | 169545.913 | 93542.81 | 172309.85 |
| ANK2 | Q01484-5 | 85116.62 | 63481.14 | 77789.56 | 101528.766 | 94470.56 |
| ANK3 | Q12955 | 154808.405 | 0 | 336682.792 | 309315.736 | 253531.09 |
| ANKFY1 | Q9P2R3-4 | 124574.14 | 189935.75 | 104536.98 | 0 | 100398.31 |
| ANKFY1 | Q9P2R3-2 | 0 | 15142.474 | 0 | 0 | 0 |
| ANKHD1 | Q8IWZ3-4 | 0 | 49978.36 | 0 | 53364.96 | 68182.72 |
| ANKHD1 | Q8IWZ3-3 | 0 | 0 | 0 | 0 | 0 |
| ANKMY2 | Q8IV38 | 0 | 0 | 0 | 0 | 83556.7 |
| ANKRD13A | Q8IZ07 | 0 | 0 | 0 | 0 | 0 |
| ANKRD17 | O75179-2 | 0 | 48630.508 | 0 | 53381.73 | 67968.82 |
| ANKRD2 | Q9GZV1 | 0 | 0 | 279675.56 | 1042403.9 | 275253.47 |
| ANKRD2 | Q9GZV1-2 | 0 | 0 | 0 | 0 | 0 |
| ANKRD27 | Q96NW4 | 0 | 0 | 0 | 0 | 0 |
| ANKRD28 | O15084-1 | 0 | 0 | 0 | 0 | 0 |
| ANKRD6 | Q9Y2G4-1 | 0 | 0 | 0 | 0 | 0 |
| ANKS1A | Q92625 | 0 | 0 | 0 | 0 | 42895.24 |
| ANLN | Q9NQW6-2 | 0 | 0 | 0 | 0 | 0 |
| ANO10 | Q9NW15-5 | 27889.496 | 31458.746 | 0 | 0 | 0 |
| ANO6 | Q4KMQ2-2 | 0 | 0 | 43895.18 | 0 | 0 |
| ANP32A | P39687 | 1048086.4 | 4451815.844 | 811606.06 | 1250865.9 | 822067.5 |
| ANP32B | Q92688-2 | 1450201.8 | 6036738.5 | 850759.75 | 1490012.2 | 586628.06 |
| ANP32E | Q9BTT0 | 685390.7 | 453316.72 | 388814.8 | 266704.72 | 667583.56 |
| ANPEP | P15144 | 0 | 0 | 0 | 0 | 0 |
| ANTXR2 | P58335-4 | 0 | 0 | 0 | 0 | 0 |
| ANXA1 | P04083 | 1830350.42 | 1438524.018 | 1063004.9 | 1059159.9 | 892157.56 |
| ANXA11 | P50995-2 | 255875.82 | 439777.72 | 289876.93 | 286786.04 | 273681.54 |
| ANXA2 | P07355 | 3306048.35 | 6177618.823 | 2477127.964 | 2310241.059 | 2288927.29 |
| ANXA3 | P12429 | 0 | 0 | 155458.67 | 0 | 0 |
| ANXA4 | P09525 | 238907.08 | 287512.56 | 264469.75 | 238089.7 | 203511.31 |
| ANXA5 | P08758 | 1904851.9 | 1933474.697 | 1480130.316 | 1363247.4 | 1120412.497 |
| ANXA6 | P08133 | 3437585 | 6121686.529 | 4927913.5 | 3477735.703 | 2609467.3 |
| ANXA7 | P20073-2 | 206967.596 | 237567.19 | 237720.05 | 55496.07 | 53102.316 |
| ANXA8 | P13928 | 0 | 0 | 0 | 0 | 0 |
| ANXA8 | P13928-3 | 0 | 0 | 0 | 0 | 0 |
| ANXA8L1 | Q5VT79 | 0 | 0 | 0 | 0 | 0 |
| AOC3 | Q16853 | 0 | 0 | 0 | 0 | 0 |
| AOC3 | Q16853-2 | 0 | 0 | 0 | 0 | 0 |
| AP1B1 | Q10567-3 | 310618.88 | 320485.66 | 269135.8 | 144788.83 | 166966.44 |
| AP1B1 | Q10567-2 | 97800.58 | 93438.016 | 146188.1 | 150869.315 | 80452.19 |

| Gene | ID | s3_32 | s3_33 | s4_41 | s4_42 | s4_43 |
|---|---|---|---|---|---|---|
| AP1G1 | O43747-2 | 100184.984 | 0 | 0 | 0 | 0 |
| AP1M1 | Q9BXS5-2 | 38090.746 | 0 | 0 | 0 | 0 |
| AP1S1 | P61966 | 0 | 0 | 0 | 0 | 0 |
| AP1S2 | P56377 | 0 | 0 | 0 | 0 | 0 |
| AP2A1 | O95782-2 | 455498.59 | 496354.59 | 424005.48 | 136842.565 | 410011.132 |
| AP2A2 | O94973-2 | 501070.88 | 675874.2 | 558831.41 | 113593.734 | 494251.14 |
| AP2A2 | O94973 | 124712.39 | 122356.055 | 113872.98 | 93698.305 | 77324.97 |
| AP2B1 | P63010-2 | 425493.625 | 514016.01 | 424967.318 | 304313.736 | 246699.884 |
| AP2M1 | Q96CW1-2 | 338580.298 | 133236.805 | 74902.695 | 90304.79 | 105360.914 |
| AP2S1 | P53680 | 215944.066 | 38102.29 | 148423.422 | 0 | 158724.28 |
| AP2S1 | P53680-2 | 0 | 36292.97 | 50060.902 | 49870.98 | 50955.33 |
| AP3B1 | O00203 | 185220.56 | 0 | 192164.95 | 0 | 170152.78 |
| AP3B1 | O00203-3 | 0 | 36184.535 | 0 | 0 | 0 |
| AP3D1 | O14617-5 | 196080.6 | 0 | 167516.03 | 0 | 171471.72 |
| AP3D1 | O14617-2 | 0 | 0 | 0 | 0 | 0 |
| AP3D1 | O14617-4 | 20825.014 | 23614.355 | 0 | 0 | 0 |
| AP3M1 | Q9Y2T2 | 124934.7 | 281729.72 | 213063.06 | 0 | 87742.4 |
| AP3M2 | P53677-2 | 0 | 0 | 0 | 0 | 0 |
| AP3S1 | Q92572 | 0 | 0 | 0 | 0 | 0 |
| APAF1 | O14727-4 | 0 | 0 | 0 | 0 | 0 |
| APCS | P02743 | 0 | 0 | 0 | 0 | 0 |
| APEH | P13798 | 146860.02 | 0 | 189440.64 | 0 | 152721.62 |
| APEX1 | P27695 | 445443.3 | 553737.25 | 369221.6 | 465683.56 | 449068.5 |
| API5 | Q9BZZ5-2 | 250901.72 | 0 | 253079.42 | 0 | 211090.98 |
| APIP | Q96GX9-3 | 0 | 0 | 0 | 0 | 0 |
| APMAP | Q9HDC9 | 511708.88 | 68039.92 | 468777.023 | 53808.29 | 573733.01 |
| APMAP | Q9HDC9-2 | 0 | 0 | 0 | 0 | 0 |
| APOA1 | P02647 | 2204280 | 1465468.808 | 2740474.75 | 4826505.5 | 1723539.823 |
| APOA2 | P02652 | 372226.38 | 0 | 314971.84 | 387725.352 | 358410.717 |
| APOA4 | P06727 | 0 | 0 | 0 | 0 | 0 |
| APOB | P04114 | 548381.64 | 438462.824 | 221147.11 | 0 | 293757.685 |
| APOBEC2 | Q9Y235 | 3078405.2 | 2170388.8 | 9228228.6 | 10420770.94 | 5030959.926 |
| APOBEC3A | P31941-2 | 0 | 0 | 0 | 0 | 0 |
| APOBEC3B | Q9UH17 | 23915.41 | 0 | 0 | 0 | 0 |
| APOC2 | P02655 | 0 | 0 | 0 | 0 | 0 |
| APOC3 | P02656 | 0 | 0 | 0 | 0 | 0 |
| APOD | P05090 | 0 | 0 | 0 | 0 | 0 |
| APOE | P02649 | 0 | 0 | 0 | 0 | 65426 |
| APOH | P02749 | 222262.94 | 1007647.44 | 180480.75 | 277432.72 | 249040.11 |
| APOL1 | O14791-2 | 0 | 0 | 0 | 0 | 0 |
| APOL4 | Q9BPW4-2 | 0 | 0 | 0 | 0 | 0 |
| APOM | O95445 | 0 | 0 | 0 | 0 | 0 |
| APOO | Q9BUR5 | 0 | 0 | 0 | 0 | 0 |

| Gene | ID | s3_32 | s3_33 | s4_41 | s4_42 | s4_43 |
|---|---|---|---|---|---|---|
| APOO | Q9BUR5-2 | 0 | 0 | 0 | 0 | 0 |
| APOOL | Q6UXV4 | 49459.06 | 55813.957 | 56003 | 66432.04 | 60756.14 |
| APP | P05067-10 | 0 | 0 | 0 | 0 | 0 |
| APPL1 | Q9UKG1 | 96223 | 143052.66 | 98803.164 | 0 | 108684.01 |
| APPL2 | Q8NEU8-3 | 0 | 0 | 0 | 0 | 0 |
| APRT | P07741 | 358399.28 | 281171.5 | 276324.53 | 336786.06 | 422706.12 |
| AQP1 | P29972 | 0 | 0 | 0 | 0 | 0 |
| AQP1 | P29972-2 | 0 | 0 | 0 | 0 | 0 |
| AQP4 | P55087-2 | 0 | 0 | 0 | 0 | 0 |
| AQR | O60306 | 57051.637 | 30254.432 | 0 | 0 | 0 |
| ARAF | P10398 | 0 | 0 | 0 | 0 | 0 |
| ARAP1 | Q96P48-1 | 94642.07 | 0 | 0 | 0 | 67679.43 |
| ARCN1 | P48444 | 571724.94 | 1507425.68 | 505260.56 | 681151.7 | 696258.9 |
| ARF3 | P61204 | 1471351.16 | 1319519.514 | 1812701.9 | 908802.1 | 1478365.1 |
| ARF4 | P18085 | 1860216.568 | 1890096.426 | 1964175.6 | 1001599.06 | 2021243.9 |
| ARF5 | P84085 | 1465481.1 | 1322330.6 | 1835115.5 | 928935.44 | 1525004.8 |
| ARF6 | P62330 | 191829.62 | 0 | 0 | 0 | 147311.55 |
| ARFGAP1 | Q8N6T3-3 | 0 | 0 | 0 | 0 | 0 |
| ARFGAP1 | Q8N6T3-2 | 0 | 0 | 0 | 0 | 0 |
| ARFGAP2 | Q8N6H7 | 0 | 42675.312 | 55412.82 | 0 | 57576.766 |
| ARFGAP3 | Q9NP61-2 | 0 | 57739.43 | 0 | 0 | 0 |
| ARFGEF1 | Q9Y6D6 | 0 | 0 | 0 | 0 | 0 |
| ARFGEF2 | Q9Y6D5 | 0 | 0 | 0 | 0 | 0 |
| ARFIP1 | P53367-2 | 0 | 0 | 0 | 0 | 0 |
| ARFIP2 | P53365-2 | 0 | 0 | 0 | 0 | 0 |
| ARFRP1 | Q13795-2 | 0 | 0 | 0 | 0 | 0 |
| ARG1 | P05089-2 | 0 | 0 | 0 | 0 | 0 |
| ARHGAP1 | Q07960 | 554682.3 | 384577.11 | 500959.3 | 237245.48 | 300594.97 |
| ARHGAP17 | Q68EM7 | 156924.28 | 0 | 0 | 0 | 170859.48 |
| ARHGAP17 | Q68EM7-2 | 0 | 0 | 0 | 0 | 0 |
| ARHGAP18 | Q8N392-2 | 0 | 0 | 0 | 0 | 0 |
| ARHGAP24 | Q8N264-2 | 0 | 0 | 0 | 0 | 0 |
| ARHGAP28 | Q9P2N2 | 0 | 0 | 0 | 0 | 0 |
| ARHGAP35 | Q9NRY4 | 0 | 0 | 0 | 0 | 0 |
| ARHGDIA | P52565 | 878419.9 | 2444492.5 | 1227019.1 | 1838416.8 | 496137.8 |
| ARHGDIB | P52566 | 314621.75 | 0 | 375267.25 | 668376.25 | 326526.78 |
| ARHGEF1 | Q92888-3 | 0 | 0 | 0 | 0 | 0 |
| ARHGEF1 | Q92888-2 | 0 | 0 | 0 | 0 | 0 |
| ARHGEF10 | O15013-4 | 0 | 0 | 0 | 0 | 0 |
| ARHGEF11 | O15085-2 | 0 | 0 | 0 | 0 | 0 |
| ARHGEF12 | Q9NZN5-2 | 0 | 0 | 0 | 0 | 0 |
| ARHGEF18 | Q6ZSZ5-1 | 0 | 0 | 0 | 0 | 0 |
| ARHGEF2 | Q92974-2 | 155939.61 | 50119.406 | 190742.88 | 43155.312 | 146836.565 |

| Gene | ID | s3_32 | s3_33 | s4_41 | s4_42 | s4_43 |
|---|---|---|---|---|---|---|
| ARHGEF40 | Q8TER5-3 | 0 | 0 | 0 | 0 | 0 |
| ARHGEF6 | Q15052 | 0 | 0 | 0 | 0 | 0 |
| ARHGEF6 | Q15052-2 | 0 | 0 | 0 | 0 | 0 |
| ARHGEF7 | Q14155-1 | 154993.47 | 40041.54 | 258539.666 | 228184.946 | 231036.305 |
| ARHGEF7 | Q14155-3 | 0 | 48992.055 | 49133.18 | 0 | 0 |
| ARID1A | O14497-2 | 0 | 0 | 0 | 0 | 0 |
| ARID1A | O14497 | 0 | 29817.895 | 0 | 0 | 0 |
| ARID1B | Q8NFD5-2 | 0 | 0 | 0 | 0 | 0 |
| ARID3A | Q99856 | 0 | 0 | 0 | 0 | 0 |
| ARID3B | Q8IVW6-3 | 0 | 0 | 0 | 0 | 0 |
| ARIH1 | Q9Y4X5 | 0 | 0 | 0 | 0 | 0 |
| ARL1 | P40616-2 | 184493.44 | 0 | 0 | 0 | 167639.36 |
| ARL1 | P40616 | 0 | 0 | 0 | 0 | 0 |
| ARL14EP | Q8N8R7 | 0 | 0 | 0 | 0 | 0 |
| ARL2 | P36404 | 0 | 0 | 0 | 0 | 0 |
| ARL2 | P36404-2 | 0 | 0 | 0 | 0 | 0 |
| ARL2BP | Q9Y2Y0-2 | 0 | 0 | 0 | 0 | 0 |
| ARL3 | P36405 | 0 | 627479.7 | 642689.25 | 0 | 427646.3 |
| ARL6IP4 | Q66PJ3 | 0 | 0 | 0 | 0 | 0 |
| ARL6IP5 | O75915 | 503283.918 | 38853.047 | 709607.87 | 437894.61 | 403979.353 |
| ARL6IP6 | Q8N6S5 | 0 | 0 | 0 | 0 | 0 |
| ARL8A | Q96BM9 | 259559.38 | 0 | 0 | 0 | 193782.64 |
| ARL8B | Q9NVJ2 | 260759.23 | 0 | 0 | 0 | 194703.4 |
| ARMC1 | Q9NVT9 | 0 | 0 | 0 | 0 | 0 |
| ARMC10 | Q8N2F6-2 | 31185.328 | 32514.936 | 0 | 0 | 0 |
| ARMC6 | Q6NXE6-2 | 0 | 0 | 0 | 0 | 0 |
| ARMC8 | Q8IUR7-2 | 0 | 0 | 0 | 0 | 0 |
| ARMCX1 | Q9P291 | 22262.967 | 0 | 0 | 0 | 0 |
| ARMCX2 | Q7L311 | 119973.743 | 115378.234 | 91731.65 | 87842.36 | 92381.14 |
| ARMCX3 | Q9UH62 | 39768.816 | 0 | 57849.773 | 58131.004 | 61335.11 |
| ARMT1 | Q9H993 | 179704.44 | 0 | 358617.56 | 0 | 297356.28 |
| ARPC1A | Q92747 | 165291.84 | 399191.62 | 0 | 0 | 171442.25 |
| ARPC1B | O15143 | 0 | 278447.78 | 0 | 0 | 0 |
| ARPC2 | O15144 | 185241.92 | 0 | 188620.53 | 0 | 194476.34 |
| ARPC3 | O15145 | 250805.4 | 0 | 0 | 0 | 0 |
| ARPC4 | P59998-3 | 567054.06 | 0 | 448418.12 | 284533.2 | 615494.4 |
| ARPC5 | O15511 | 173760.23 | 358635.06 | 146727.55 | 0 | 223826.62 |
| ARPC5 | O15511-2 | 0 | 0 | 0 | 0 | 0 |
| ARPC5L | Q9BPX5 | 200538.67 | 0 | 169503.44 | 0 | 218529.9 |
| ARPIN | Q7Z6K5-2 | 0 | 0 | 0 | 0 | 0 |
| ARRB1 | P49407-2 | 0 | 0 | 0 | 0 | 0 |
| ARSA | P15289-2 | 0 | 0 | 0 | 0 | 0 |
| ARSB | P15848 | 0 | 0 | 0 | 0 | 0 |

| Gene | ID | s3_32 | s3_33 | s4_41 | s4_42 | s4_43 |
|---|---|---|---|---|---|---|
| ARSK | Q6UWY0 | 0 | 0 | 0 | 0 | 0 |
| ART3 | Q13508 | 0 | 0 | 0 | 0 | 0 |
| ART3 | Q13508-2 | 0 | 0 | 0 | 0 | 0 |
| ARVCF | O00192-2 | 0 | 0 | 60363.75 | 68190.08 | 66523.92 |
| ARX | Q96QS3 | 0 | 0 | 0 | 0 | 0 |
| AS3MT | Q9HBK9-2 | 0 | 0 | 0 | 0 | 0 |
| ASAH1 | Q13510-2 | 204371.3 | 278031.22 | 646225 | 405059.47 | 275725.2 |
| ASAP1 | Q9ULH1-2 | 0 | 0 | 0 | 0 | 0 |
| ASAP2 | O43150-2 | 0 | 0 | 0 | 0 | 0 |
| ASAP3 | Q8TDY4-3 | 0 | 0 | 0 | 0 | 0 |
| ASB5 | Q8WWX0-2 | 0 | 0 | 0 | 0 | 0 |
| ASB9 | Q96DX5-2 | 0 | 0 | 0 | 0 | 0 |
| ASCC3 | Q8N3C0 | 0 | 0 | 0 | 0 | 0 |
| ASF1A | Q9Y294 | 0 | 0 | 0 | 0 | 0 |
| ASH2L | Q9UBL3 | 0 | 0 | 0 | 0 | 0 |
| ASH2L | Q9UBL3-2 | 0 | 0 | 0 | 0 | 0 |
| ASMTL | O95671 | 262846.8 | 0 | 298456.78 | 0 | 162758.12 |
| ASMTL | O95671-2 | 0 | 0 | 0 | 0 | 0 |
| ASNS | P08243-2 | 0 | 0 | 0 | 0 | 0 |
| ASPA | P45381 | 0 | 0 | 0 | 0 | 0 |
| ASPH | Q12797-10 | 654529.997 | 667039.805 | 661673.764 | 419596.084 | 436893.29 |
| ASPH | Q12797-3 | 0 | 0 | 0 | 0 | 0 |
| ASPN | Q9BXN1 | 597661.444 | 368957.9 | 252444.02 | 340956.76 | 329740.9 |
| ASPRV1 | Q53RT3 | 0 | 0 | 0 | 0 | 0 |
| ASPSCR1 | Q9BZE9-2 | 0 | 0 | 0 | 0 | 0 |
| ASS1 | P00966 | 102214.24 | 0 | 125661.92 | 0 | 108311.625 |
| ATAD1 | Q8NBU5 | 0 | 0 | 43256.47 | 41860.375 | 51981.992 |
| ATAD3A | Q9NVI7-2 | 77751.336 | 66969.05 | 60057.652 | 63359.43 | 68598.805 |
| ATAD3B | Q5T9A4 | 66740.93 | 46785.914 | 0 | 0 | 0 |
| ATF2 | P15336-2 | 0 | 0 | 0 | 0 | 0 |
| ATF7 | P17544-2 | 0 | 0 | 0 | 0 | 0 |
| ATF7IP | Q6VMQ6-2 | 0 | 0 | 0 | 0 | 0 |
| ATG16L1 | Q676U5-2 | 0 | 0 | 0 | 0 | 0 |
| ATG3 | Q9NT62 | 0 | 284455.8 | 0 | 0 | 0 |
| ATG4A | Q8WYN0-2 | 0 | 0 | 0 | 0 | 0 |
| ATG4B | Q9Y4P1-2 | 106172.15 | 0 | 0 | 0 | 0 |
| ATG5 | Q9H1Y0 | 0 | 0 | 0 | 0 | 0 |
| ATG7 | O95352 | 130587.77 | 0 | 0 | 0 | 0 |
| ATG7 | O95352-2 | 0 | 0 | 0 | 0 | 0 |
| ATG9A | Q7Z3C6 | 0 | 0 | 0 | 0 | 0 |
| ATIC | P31939 | 354823.16 | 410580.84 | 390661.75 | 340780.38 | 488315.56 |
| ATIC | P31939-2 | 0 | 0 | 0 | 0 | 0 |
| ATL2 | Q8NHH9-2 | 68888.05 | 0 | 73512.625 | 0 | 89023.42 |

| Gene | ID | s3_32 | s3_33 | s4_41 | s4_42 | s4_43 |
|---|---|---|---|---|---|---|
| ATL3 | Q6DD88 | 208663.443 | 28848.268 | 195836.33 | 0 | 165452.06 |
| ATM | Q13315 | 0 | 0 | 0 | 0 | 0 |
| ATOX1 | O00244 | 0 | 0 | 0 | 0 | 0 |
| ATP11C | Q8NB49-2 | 0 | 0 | 0 | 0 | 0 |
| ATP12A | P54707-2 | 0 | 0 | 0 | 0 | 0 |
| ATP13A1 | Q9HD20 | 43390.61 | 42683.36 | 34920.555 | 36480.223 | 0 |
| ATP1A1 | P05023-3 | 184768.28 | 412023.33 | 182614.65 | 195002.495 | 135781.05 |
| ATP1A2 | P50993 | 144555.1 | 419176.04 | 149944.89 | 203251.93 | 74814.88 |
| ATP1A4 | Q13733 | 114816.89 | 411379.28 | 0 | 0 | 0 |
| ATP1B1 | P05026-2 | 95123.02 | 28840.537 | 0 | 0 | 128299.664 |
| ATP1B3 | P54709 | 0 | 421048.966 | 0 | 54440.8 | 0 |
| ATP1B4 | Q9UN42-2 | 217670.806 | 0 | 420396.77 | 369726.91 | 277391.34 |
| ATP2A1 | O14983-2 | 805467.16 | 1032926.281 | 1614053.74 | 978054.62 | 1147614.49 |
| ATP2A1 | O14983 | 544799.5 | 247879.2 | 1539605.1 | 1537922.4 | 1039770.8 |
| ATP2A2 | P16615-2 | 1691262.87 | 1516262.9 | 2488013.066 | 1587686.79 | 1680973.86 |
| ATP2A2 | P16615-3 | 422919.38 | 268829 | 735482 | 607641.3 | 500626.2 |
| ATP2A3 | Q93084-2 | 965006.19 | 1631177.9 | 2609114.7 | 2720899.24 | 2260289.04 |
| ATP2B1 | P20020-1 | 327134.165 | 376479.107 | 320015.262 | 67489.82 | 242627.86 |
| ATP2B4 | P23634-6 | 252082.19 | 439440.06 | 246062.52 | 0 | 167971.55 |
| ATP2B4 | P23634-2 | 39782.707 | 46919.504 | 49649.43 | 61295.914 | 56097.84 |
| ATP2C1 | P98194-2 | 27731.51 | 25423.867 | 0 | 0 | 0 |
| ATP4A | P20648 | 0 | 0 | 0 | 0 | 0 |
| ATP5F1A | P25705 | 3715334.1 | 3999727.609 | 4702698.103 | 4024841.786 | 3906268.86 |
| ATP5F1B | P06576 | 4739098.18 | 8293306.88 | 5401021.137 | 6005721.74 | 3876805.55 |
| ATP5F1C | P36542 | 322447.06 | 0 | 445287.53 | 413151.03 | 243281.67 |
| ATP5F1C | P36542-2 | 103676.875 | 134741.5 | 60560.6 | 48511.75 | 0 |
| ATP5F1D | P30049 | 77350.44 | 0 | 113466.61 | 0 | 99275.31 |
| ATP5F1E | P56381 | 0 | 0 | 0 | 0 | 0 |
| ATP5MC1 | P05496 | 0 | 0 | 0 | 0 | 0 |
| ATP5MD | Q96IX5 | 0 | 0 | 0 | 0 | 0 |
| ATP5ME | P56385 | 0 | 0 | 0 | 0 | 0 |
| ATP5MF | P56134-2 | 100803.164 | 401058.54 | 0 | 0 | 0 |
| ATP5MF | P56134-3 | 0 | 0 | 0 | 0 | 0 |
| ATP5MG | O75964 | 0 | 0 | 0 | 0 | 0 |
| ATP5MPL | P56378 | 0 | 0 | 0 | 0 | 0 |
| ATP5PB | P24539 | 189738.93 | 89746.22 | 240476.36 | 62388.855 | 191656.665 |
| ATP5PD | O75947 | 614495.55 | 1257687.39 | 748304.24 | 887143.75 | 453642.68 |
| ATP5PF | P18859-2 | 100716.01 | 77316.67 | 0 | 0 | 0 |
| ATP5PO | P48047 | 550091.49 | 934858.71 | 504345.54 | 619469.46 | 306620.38 |
| ATP6AP1 | Q15904 | 0 | 28185.758 | 0 | 0 | 0 |
| ATP6AP2 | O75787-2 | 28943.79 | 0 | 0 | 0 | 0 |
| ATP6V0A1 | Q93050-1 | 0 | 0 | 0 | 0 | 0 |
| ATP6V0A2 | Q9Y487 | 0 | 0 | 0 | 0 | 0 |

| Gene | ID | s3_32 | s3_33 | s4_41 | s4_42 | s4_43 |
|---|---|---|---|---|---|---|
| ATP6V0C | P27449 | 0 | 0 | 0 | 0 | 0 |
| ATP6V0D1 | P61421 | 135277.814 | 30699.605 | 43906.527 | 41787.73 | 98344.27 |
| ATP6V1A | P38606 | 186824.97 | 402883.03 | 150775.86 | 0 | 167412.61 |
| ATP6V1A | P38606-2 | 0 | 0 | 0 | 0 | 0 |
| ATP6V1B1 | P15313 | 0 | 0 | 0 | 0 | 0 |
| ATP6V1B2 | P21281 | 156660.53 | 495024.94 | 109659.87 | 167630.12 | 131712.86 |
| ATP6V1C1 | P21283 | 0 | 0 | 0 | 0 | 0 |
| ATP6V1D | Q9Y5K8 | 0 | 0 | 0 | 0 | 0 |
| ATP6V1E1 | P36543 | 0 | 158696.3 | 0 | 0 | 0 |
| ATP6V1E1 | P36543-2 | 0 | 0 | 0 | 0 | 0 |
| ATP6V1F | Q16864-2 | 0 | 0 | 0 | 0 | 0 |
| ATP6V1G1 | O75348 | 0 | 0 | 0 | 0 | 0 |
| ATP6V1H | Q9UI12-2 | 126222.41 | 0 | 0 | 0 | 105808.38 |
| ATP9A | O75110 | 0 | 0 | 50911.23 | 0 | 0 |
| ATPAF1 | Q5TC12-2 | 0 | 0 | 0 | 0 | 0 |
| ATPAF2 | Q8N5M1 | 0 | 0 | 84429.95 | 0 | 66451.875 |
| ATR | Q13535-2 | 0 | 0 | 0 | 0 | 0 |
| ATRX | P46100-3 | 0 | 0 | 0 | 0 | 33897.145 |
| ATRX | P46100-2 | 0 | 0 | 0 | 0 | 0 |
| ATXN10 | Q9UBB4 | 105830.375 | 0 | 70378.875 | 0 | 73720.03 |
| ATXN10 | Q9UBB4-2 | 0 | 0 | 0 | 0 | 0 |
| ATXN2 | Q99700-2 | 0 | 24031.148 | 0 | 0 | 0 |
| ATXN2L | Q8WWM7-2 | 0 | 0 | 0 | 0 | 0 |
| ATXN7 | O15265-2 | 0 | 0 | 0 | 0 | 0 |
| ATXN7L3B | Q96GX2 | 0 | 0 | 0 | 0 | 0 |
| AUTS2 | Q8WXX7-2 | 0 | 0 | 0 | 0 | 0 |
| AVEN | Q9NQS1 | 0 | 0 | 0 | 0 | 0 |
| AVIL | O75366-2 | 0 | 0 | 0 | 0 | 0 |
| AZGP1 | P25311 | 0 | 0 | 0 | 0 | 0 |
| AZU1 | P20160 | 0 | 0 | 0 | 0 | 0 |
| B2M | P61769 | 164968.1 | 0 | 289049.9 | 0 | 0 |
| B3GALNT1 | O75752 | 0 | 0 | 0 | 0 | 0 |
| B3GALT6 | Q96L58 | 0 | 0 | 0 | 0 | 0 |
| B3GAT3 | O94766-2 | 0 | 0 | 0 | 0 | 0 |
| B3GLCT | Q6Y288 | 156547.69 | 446249.3 | 240649.4 | 394140.84 | 178572.17 |
| B4GALT1 | P15291-2 | 0 | 0 | 0 | 0 | 0 |
| BABAM1 | Q9NWV8 | 0 | 0 | 0 | 0 | 0 |
| BABAM1 | Q9NWV8-3 | 0 | 0 | 0 | 0 | 0 |
| BABAM2 | Q9NXR7 | 0 | 0 | 0 | 0 | 0 |
| BABAM2 | Q9NXR7-1 | 0 | 0 | 0 | 0 | 0 |
| BAG1 | Q99933-3 | 91188.29 | 0 | 0 | 0 | 97979.17 |
| BAG2 | O95816 | 102223.94 | 70135.81 | 70014.875 | 58575.33 | 72473.29 |
| BAG3 | O95817 | 0 | 0 | 0 | 0 | 0 |

| Gene | ID | s3_32 | s3_33 | s4_41 | s4_42 | s4_43 |
| --- | --- | --- | --- | --- | --- | --- |
| BAG4 | O95429-2 | 0 | 0 | 0 | 0 | 0 |
| BAG5 | Q9UL15-2 | 66145.11 | 0 | 0 | 122318.4 | 64323.992 |
| BAG6 | P46379-2 | 99190.734 | 0 | 0 | 0 | 83173.16 |
| BAK1 | Q16611 | 0 | 0 | 0 | 0 | 0 |
| BANF1 | O75531 | 0 | 1946263.155 | 992752.49 | 2389882.2 | 377598.94 |
| BAP18 | Q8IXM2-3 | 0 | 0 | 0 | 0 | 0 |
| BASP1 | P80723 | 0 | 0 | 0 | 0 | 0 |
| BAX | Q07812-2 | 0 | 0 | 0 | 67388.96 | 0 |
| BAZ1B | Q9UIG0-2 | 0 | 0 | 0 | 0 | 26676.844 |
| BBS5 | Q8N3I7 | 0 | 0 | 0 | 0 | 0 |
| BCAM | P50895 | 210976.75 | 0 | 384961.51 | 313839.95 | 416166.94 |
| BCAP31 | P51572-2 | 740678.3 | 425699.75 | 577021.44 | 315175.93 | 383432.33 |
| BCAR1 | P56945-3 | 0 | 0 | 0 | 0 | 0 |
| BCAS2 | O75934 | 53644.7 | 75118.305 | 0 | 0 | 0 |
| BCAS3 | Q9H6U6-2 | 0 | 0 | 0 | 0 | 0 |
| BCAT1 | P54687-5 | 203377.27 | 322495.1 | 240614.38 | 0 | 258863.97 |
| BCAT1 | P54687-2 | 0 | 0 | 0 | 0 | 0 |
| BCAT2 | O15382 | 95570.61 | 0 | 0 | 0 | 0 |
| BCCIP | Q9P287-3 | 0 | 226755.81 | 407566.25 | 0 | 170564.14 |
| BCHE | P06276 | 255721.72 | 0 | 0 | 0 | 0 |
| BCKDHA | P12694 | 0 | 0 | 0 | 0 | 0 |
| BCKDHA | P12694-2 | 0 | 0 | 0 | 0 | 0 |
| BCKDHB | P21953 | 93348.02 | 0 | 0 | 0 | 0 |
| BCKDK | O14874-2 | 0 | 0 | 0 | 0 | 0 |
| BCL11A | Q9H165-6 | 0 | 0 | 0 | 0 | 0 |
| BCL11A | Q9H165 | 0 | 0 | 0 | 0 | 0 |
| BCL11B | Q9C0K0-2 | 0 | 0 | 0 | 0 | 0 |
| BCL2 | P10415-2 | 0 | 0 | 0 | 0 | 0 |
| BCL2L13 | Q9BXK5 | 103089.8 | 0 | 102198.51 | 0 | 121234.85 |
| BCL7C | Q8WUZ0 | 0 | 0 | 0 | 0 | 0 |
| BCL9 | O00512 | 0 | 0 | 0 | 0 | 0 |
| BCL9L | Q86UU0-2 | 0 | 0 | 0 | 0 | 0 |
| BCLAF1 | Q9NYF8-2 | 0 | 0 | 0 | 0 | 0 |
| BCS1L | Q9Y276 | 0 | 0 | 0 | 0 | 0 |
| BDH1 | Q02338 | 0 | 0 | 0 | 0 | 0 |
| BDH2 | Q9BUT1 | 0 | 0 | 0 | 0 | 0 |
| BEND5 | Q7L4P6-2 | 0 | 0 | 0 | 0 | 0 |
| BET1 | O15155 | 41436.867 | 45558.137 | 46194.74 | 60401.93 | 0 |
| BET1L | Q9NYM9 | 0 | 0 | 0 | 0 | 0 |
| BGLAP | P02818 | 0 | 0 | 0 | 0 | 0 |
| BGN | P21810 | 388243.62 | 625050.305 | 431398.072 | 657436.28 | 495966.44 |
| BICD2 | Q8TD16-2 | 53319.12 | 0 | 0 | 0 | 0 |
| BICRA | Q9NZM4-2 | 0 | 0 | 0 | 0 | 0 |

| Gene | ID | s3_32 | s3_33 | s4_41 | s4_42 | s4_43 |
|---|---|---|---|---|---|---|
| BID | P55957 | 0 | 0 | 0 | 0 | 100211.74 |
| BIN1 | O00499-3 | 1899216.6 | 1805430.8 | 4394457.79 | 5180978.06 | 4862039.16 |
| BIN1 | O00499-10 | 0 | 0 | 43774.176 | 0 | 0 |
| BIRC6 | Q9NR09 | 0 | 0 | 0 | 0 | 0 |
| BLMH | Q13867 | 277504.8 | 0 | 221466.92 | 0 | 285877.2 |
| BLOC1S2 | Q6QNY1-2 | 0 | 0 | 0 | 0 | 0 |
| BLOC1S5 | Q8TDH9-2 | 0 | 0 | 0 | 0 | 0 |
| BLOC1S6 | Q9UL45 | 0 | 0 | 0 | 0 | 0 |
| BLVRA | P53004 | 0 | 0 | 0 | 0 | 91369.07 |
| BLVRB | P30043 | 970289.9 | 1146911 | 761415.7 | 1259712 | 650597.44 |
| BMI1 | P35226 | 0 | 0 | 0 | 0 | 0 |
| BMP2K | Q9NSY1 | 0 | 0 | 0 | 0 | 0 |
| BMS1 | Q14692 | 0 | 0 | 0 | 0 | 0 |
| BNIP1 | Q12981-1 | 0 | 0 | 0 | 0 | 0 |
| BOC | Q9BWV1-2 | 0 | 0 | 0 | 0 | 0 |
| BOD1L1 | Q8NFC6 | 0 | 0 | 0 | 0 | 0 |
| BOLA2 | Q9H3K6 | 0 | 0 | 0 | 0 | 0 |
| BOP1 | Q14137-2 | 0 | 0 | 0 | 0 | 0 |
| BPGM | P07738 | 0 | 232732.83 | 0 | 0 | 0 |
| BPHL | Q86WA6-2 | 0 | 0 | 0 | 0 | 217054.22 |
| BPI | P17213 | 0 | 0 | 0 | 0 | 0 |
| BPNT1 | O95861-2 | 0 | 0 | 169986.89 | 0 | 106375.77 |
| BPNT2 | Q9NX62 | 94334.51 | 34999.062 | 0 | 0 | 49683.188 |
| BPTF | Q12830-2 | 0 | 0 | 0 | 0 | 0 |
| BRAT1 | Q6PJG6 | 0 | 0 | 0 | 0 | 0 |
| BRCC3 | P46736-2 | 0 | 0 | 0 | 0 | 0 |
| BRD3 | Q15059 | 0 | 0 | 0 | 0 | 139602.58 |
| BRD4 | O60885 | 0 | 0 | 0 | 0 | 0 |
| BRD4 | O60885-2 | 0 | 0 | 0 | 0 | 0 |
| BRD7 | Q9NPI1-2 | 0 | 0 | 0 | 0 | 0 |
| BRD9 | Q9H8M2 | 0 | 0 | 0 | 0 | 0 |
| BRF1 | Q92994-3 | 0 | 0 | 0 | 0 | 0 |
| BRF1 | Q92994-2 | 0 | 0 | 0 | 0 | 0 |
| BRI3BP | Q8WY22 | 0 | 0 | 0 | 0 | 0 |
| BRIX1 | Q8TDN6 | 82733.586 | 0 | 0 | 0 | 0 |
| BRMS1 | Q9HCU9 | 0 | 0 | 0 | 0 | 0 |
| BRMS1L | Q5PSV4-2 | 0 | 0 | 0 | 0 | 0 |
| BROX | Q5VW32-2 | 0 | 0 | 0 | 0 | 0 |
| BSCL2 | Q96G97 | 0 | 0 | 0 | 0 | 0 |
| BSG | P35613-2 | 47202.016 | 338963.38 | 0 | 0 | 0 |
| BSN | Q9UPA5 | 0 | 0 | 0 | 0 | 0 |
| BST2 | Q10589-2 | 0 | 0 | 0 | 0 | 0 |
| BTAF1 | O14981 | 0 | 0 | 0 | 0 | 0 |

| Gene | ID | s3_32 | s3_33 | s4_41 | s4_42 | s4_43 |
|---|---|---|---|---|---|---|
| BTD | P43251-2 | 0 | 0 | 0 | 0 | 0 |
| BTF3 | P20290-2 | 370144.6 | 899924.7 | 470838.8 | 745658.22 | 464106 |
| BTF3L4 | Q96K17 | 444692.22 | 418288.4 | 589487.1 | 933288.136 | 355664.4 |
| BUB3 | O43684-2 | 0 | 224692.36 | 0 | 0 | 91869.984 |
| BUD23 | O43709-3 | 0 | 0 | 0 | 0 | 0 |
| BUD31 | P41223-2 | 0 | 0 | 0 | 0 | 0 |
| BYSL | Q13895 | 0 | 0 | 0 | 0 | 0 |
| BZW1 | Q7L1Q6-3 | 0 | 0 | 0 | 0 | 0 |
| BZW2 | Q9Y6E2 | 426334.97 | 0 | 562181 | 392580.7 | 552398 |
| C11orf54 | Q9H0W9-2 | 165518.7 | 226765.28 | 187927.3 | 0 | 134150.3 |
| C11orf68 | Q9H3H3 | 0 | 0 | 0 | 0 | 0 |
| C11orf95 | C9JLR9 | 0 | 0 | 0 | 0 | 0 |
| C12orf57 | Q99622 | 0 | 0 | 91034.32 | 0 | 0 |
| C17orf75 | Q9HAS0 | 0 | 0 | 0 | 0 | 0 |
| C19orf25 | Q9UFG5-2 | 0 | 0 | 0 | 0 | 0 |
| C1orf174 | Q8IYL3 | 0 | 0 | 0 | 0 | 0 |
| C1QA | P02745 | 0 | 0 | 0 | 0 | 0 |
| C1QB | P02746 | 0 | 44103.086 | 0 | 0 | 133984.8 |
| C1QBP | Q07021 | 1430072.94 | 1715800.446 | 1424905.12 | 1757559.737 | 795367.06 |
| C1QC | P02747 | 0 | 0 | 0 | 0 | 0 |
| C1QTNF3 | Q9BXJ4-2 | 0 | 0 | 0 | 0 | 0 |
| C1R | P00736 | 78476 | 0 | 85608.836 | 0 | 134673.8 |
| C1S | P09871 | 67599.555 | 0 | 0 | 0 | 96315.99 |
| C2 | P06681-3 | 0 | 0 | 0 | 0 | 0 |
| C20orf27 | Q9GZN8-2 | 0 | 0 | 0 | 0 | 0 |
| C2CD5 | Q86YS7-3 | 0 | 0 | 0 | 0 | 0 |
| C2orf49 | Q9BVC5-2 | 0 | 0 | 0 | 0 | 0 |
| C3 | P01024 | 435195.03 | 0 | 455041.06 | 454292.566 | 403818.06 |
| C3orf38 | Q5JPI3-2 | 0 | 0 | 0 | 0 | 0 |
| C4A | P0C0L4 | 190780.16 | 0 | 193522.83 | 0 | 201188.53 |
| C4A | P0C0L4-2 | 0 | 0 | 0 | 0 | 0 |
| C4B | P0C0L5 | 190780.16 | 0 | 193522.83 | 0 | 201188.53 |
| C4BPA | P04003 | 0 | 0 | 0 | 0 | 0 |
| C4BPB | P20851-2 | 0 | 0 | 0 | 0 | 0 |
| C4orf46 | Q504U0 | 0 | 0 | 0 | 0 | 0 |
| C4orf54 | D6RIA3 | 0 | 0 | 0 | 0 | 0 |
| C5 | P01031 | 88624.875 | 0 | 0 | 0 | 89255.484 |
| C5orf24 | Q7Z6I8 | 0 | 0 | 0 | 0 | 0 |
| C5orf24 | Q7Z6I8-2 | 0 | 0 | 0 | 0 | 0 |
| C5orf51 | A6NDU8 | 0 | 0 | 0 | 0 | 0 |
| C6 | P13671 | 0 | 0 | 0 | 0 | 0 |
| C6orf120 | Q7Z4R8 | 0 | 0 | 0 | 0 | 0 |
| C6orf136 | Q5SQH8-2 | 0 | 0 | 0 | 0 | 0 |

| Gene | ID | s3_32 | s3_33 | s4_41 | s4_42 | s4_43 |
|---|---|---|---|---|---|---|
| C7 | P10643 | 0 | 0 | 0 | 0 | 0 |
| C7orf26 | Q96N11-2 | 0 | 0 | 0 | 0 | 0 |
| C7orf50 | Q9BRJ6 | 0 | 0 | 0 | 0 | 0 |
| C8A | P07357 | 0 | 0 | 0 | 0 | 0 |
| C8B | P07358 | 0 | 0 | 0 | 0 | 0 |
| C8orf33 | Q9H7E9-2 | 0 | 0 | 0 | 0 | 0 |
| C8orf82 | Q6P1X6 | 0 | 0 | 0 | 0 | 0 |
| C9 | P02748 | 0 | 0 | 0 | 0 | 0 |
| C9orf64 | Q5T6V5 | 175588.39 | 0 | 264746.44 | 190533.44 | 348530.4 |
| C9orf78 | Q9NZ63 | 0 | 0 | 0 | 0 | 0 |
| CA1 | P00915 | 176603.06 | 0 | 159209.34 | 0 | 147075.3 |
| CA2 | P00918 | 947776.7 | 2225557 | 7988283 | 0 | 1664320.2 |
| CA3 | P07451 | 4770132.5 | 2590221.5 | 31170584.5 | 35962812 | 17245705.09 |
| CAAP1 | Q9H8G2 | 0 | 0 | 0 | 0 | 0 |
| CAB39 | Q9Y376 | 86028.88 | 0 | 134916.95 | 0 | 146865.28 |
| CAB39L | Q9H9S4 | 0 | 0 | 0 | 0 | 0 |
| CACNA1I | Q9P0X4-2 | 0 | 0 | 0 | 0 | 0 |
| CACNA1S | Q13698 | 25605.629 | 0 | 45090.98 | 47445.02 | 0 |
| CACNA2D1 | P54289-5 | 139773.28 | 0 | 250606.38 | 318371.97 | 179223.55 |
| CACNA2D1 | P54289-2 | 0 | 0 | 58132.36 | 51910.6 | 38619.062 |
| CACNA2D1 | P54289 | 39516.15 | 35637.562 | 75646.84 | 83015.16 | 56047.613 |
| CACNA2D2 | Q9NY47-2 | 0 | 0 | 0 | 0 | 0 |
| CACNB1 | Q02641-2 | 0 | 0 | 192269.324 | 196159.76 | 204596.183 |
| CACNG1 | Q06432 | 0 | 0 | 0 | 0 | 0 |
| CACTIN | Q8WUQ7-2 | 0 | 0 | 0 | 0 | 0 |
| CACYBP | Q9HB71 | 260847.73 | 921319 | 329698.03 | 0 | 248361.12 |
| CACYBP | Q9HB71-3 | 0 | 0 | 0 | 0 | 0 |
| CAD | P27708 | 258779.475 | 308118.913 | 63193.934 | 62631.035 | 67239.016 |
| CADM1 | Q9BY67-3 | 0 | 0 | 0 | 0 | 0 |
| CADM1 | Q9BY67-2 | 0 | 14028.356 | 0 | 0 | 0 |
| CADM4 | Q8NFZ8 | 0 | 0 | 0 | 0 | 0 |
| CALCRL | Q16602 | 0 | 0 | 0 | 0 | 0 |
| CALD1 | Q05682 | 155389.5 | 859820.75 | 179779.42 | 257350.64 | 157864.56 |
| CALD1 | Q05682-5 | 155389.5 | 859820.75 | 179779.42 | 257350.64 | 157864.56 |
| CALD1 | Q05682-4 | 0 | 45597.13 | 0 | 0 | 0 |
| CALD1 | Q05682-2 | 0 | 0 | 0 | 0 | 0 |
| CALM1 | P0DP23 | 2477817.8 | 4852947.164 | 2177456.41 | 3870080.816 | 1591219.35 |
| CALML3 | P27482 | 0 | 0 | 0 | 0 | 0 |
| CALML5 | Q9NZT1 | 0 | 0 | 0 | 0 | 0 |
| CALR | P27797 | 3283952.8 | 6288420.375 | 2691943.57 | 2802428.5 | 1891302.1 |
| CALU | O43852-2 | 1049787.1 | 1147833 | 1101795.4 | 1257979.9 | 874766.56 |
| CALU | O43852-3 | 1046685.44 | 1169824.2 | 1222695.91 | 1257989.5 | 961565.364 |
| CAMK1D | Q8IU85 | 0 | 0 | 0 | 0 | 0 |

| Gene | ID | s3_32 | s3_33 | s4_41 | s4_42 | s4_43 |
| --- | --- | --- | --- | --- | --- | --- |
| CAMK2A | Q9UQM7 | 88909.125 | 0 | 194096.72 | 134154.75 | 94349.08 |
| CAMK2A | Q9UQM7-2 | 91912.096 | 61592.137 | 129330.178 | 130723.342 | 111891.71 |
| CAMK2B | Q13554-2 | 0 | 0 | 0 | 58026.83 | 0 |
| CAMK2B | Q13554 | 60094.984 | 61406.16 | 113310.27 | 43486.54 | 0 |
| CAMK2D | Q13557-10 | 418467.5 | 178920.48 | 741964.75 | 339641.1 | 456377.4 |
| CAMK2D | Q13557-3 | 510504.99 | 331949.15 | 931859.95 | 551519.27 | 689505.07 |
| CAMK2D | Q13557-11 | 92037.49 | 181221.422 | 239594.497 | 259752.608 | 233127.67 |
| CAMK2G | Q13555-10 | 0 | 0 | 105468.9 | 58026.83 | 0 |
| CAMK2G | Q13555-11 | 46743.336 | 50708.973 | 74552.95 | 71090.97 | 77273.27 |
| CAMK4 | Q16566 | 0 | 0 | 0 | 0 | 0 |
| CAMKK2 | Q96RR4-2 | 0 | 0 | 0 | 0 | 0 |
| CAMLG | P49069 | 0 | 0 | 0 | 0 | 0 |
| CAMP | P49913 | 0 | 0 | 0 | 0 | 0 |
| CAND1 | Q86VP6 | 617546.43 | 759332.71 | 605950.06 | 28859.293 | 574290.7 |
| CAND1 | Q86VP6-2 | 0 | 0 | 0 | 0 | 0 |
| CAND2 | O75155 | 65676.375 | 0 | 43626.652 | 66277.75 | 29042.479 |
| CANT1 | Q8WVQ1-3 | 0 | 0 | 0 | 0 | 0 |
| CANX | P27824-2 | 1479007.48 | 1897217.36 | 1502853.24 | 1158131.97 | 697000.44 |
| CAP1 | Q01518 | 614946.5 | 596640.905 | 531211.5 | 499205.3 | 449698.25 |
| CAP2 | P40123 | 239107.25 | 867917.1 | 520629.72 | 667365.56 | 315480.47 |
| CAP2 | P40123-2 | 0 | 0 | 0 | 0 | 0 |
| CAPG | P40121 | 278666.72 | 495996.84 | 162123.23 | 0 | 259336.28 |
| CAPN1 | P07384 | 312160.36 | 537343.993 | 431264.66 | 0 | 277157.34 |
| CAPN2 | P17655 | 356851.22 | 350289.435 | 232870.69 | 195670.92 | 382982.22 |
| CAPN2 | P17655-2 | 0 | 0 | 0 | 0 | 0 |
| CAPN3 | P20807 | 106769.66 | 0 | 447532.1 | 377540.7 | 299720.25 |
| CAPN3 | P20807-2 | 0 | 0 | 0 | 0 | 0 |
| CAPN5 | O15484 | 0 | 0 | 0 | 0 | 0 |
| CAPN6 | Q9Y6Q1 | 165722.84 | 197396.272 | 181796.61 | 0 | 125673.59 |
| CAPNS1 | P04632 | 708766.8 | 356517.5 | 652345.35 | 565610.9 | 996302.8 |
| CAPNS2 | Q96L46 | 0 | 0 | 0 | 0 | 0 |
| CAPRIN1 | Q14444-2 | 189572.53 | 78451.18 | 246875.503 | 80321.516 | 256020.9 |
| CAPZA1 | P52907 | 651042.72 | 2692597.656 | 738752.42 | 1321167.73 | 542955.244 |
| CAPZA2 | P47755 | 588970.31 | 1836878.75 | 1128262.48 | 1870957.627 | 760479.03 |
| CAPZB | P47756 | 103219.96 | 455245.983 | 230087.368 | 235215.22 | 149665.88 |
| CAPZB | P47756-2 | 103219.96 | 420830.3 | 177499.61 | 235215.22 | 149665.88 |
| CARD19 | Q96LW7-2 | 0 | 0 | 0 | 0 | 0 |
| CARHSP1 | Q9Y2V2 | 187901.05 | 1567683.4 | 329402.1 | 817638 | 335783.5 |
| CARM1 | Q86X55-1 | 294717.184 | 116314.623 | 258247.62 | 68609.75 | 303435.35 |
| CARNS1 | A5YM72-3 | 0 | 0 | 63148.24 | 0 | 76942.59 |
| CARS1 | P49589-2 | 92350.3 | 0 | 0 | 0 | 60532.316 |
| CASD1 | Q96PB1 | 0 | 0 | 0 | 0 | 0 |
| CASK | O14936-3 | 130144.35 | 129297.53 | 0 | 0 | 120228.19 |

| Gene | ID | s3_32 | s3_33 | s4_41 | s4_42 | s4_43 |
| --- | --- | --- | --- | --- | --- | --- |
| CASK | O14936-2 | 0 | 0 | 0 | 0 | 0 |
| CASP1 | P29466-2 | 0 | 0 | 0 | 0 | 0 |
| CASP14 | P31944 | 0 | 0 | 0 | 0 | 0 |
| CASP3 | P42574 | 128320.97 | 0 | 186329.3 | 112476.54 | 150501.97 |
| CASP6 | P55212 | 0 | 0 | 0 | 0 | 0 |
| CASP7 | P55210-3 | 0 | 0 | 0 | 0 | 0 |
| CASQ1 | P31415 | 632328.52 | 1198410.6 | 5243747.707 | 9991167.45 | 3126457.8 |
| CASQ2 | O14958 | 2043529.8 | 1564116.6 | 4051152.65 | 7072676.766 | 3127404.91 |
| CAST | P20810-2 | 116620.19 | 188786.52 | 207452.4 | 395775.8 | 104721.11 |
| CAST | P20810-6 | 116456.05 | 188520.81 | 207160.4 | 395218.75 | 104573.14 |
| CAST | P20810-10 | 0 | 0 | 0 | 0 | 0 |
| CASTOR2 | A6NHX0 | 0 | 0 | 0 | 0 | 0 |
| CAT | P04040 | 462653.44 | 704746.44 | 500993.6 | 719349.44 | 299656.62 |
| CATSPERE | Q5SY80-2 | 0 | 0 | 0 | 0 | 0 |
| CAV1 | Q03135 | 198839.58 | 118984.46 | 431189.7 | 274868.5 | 320613.98 |
| CAV2 | P51636-2 | 0 | 0 | 0 | 71690 | 0 |
| CAV3 | P56539 | 46973.61 | 29961.723 | 108240.25 | 124624.586 | 191597.05 |
| CAVIN1 | Q6NZI2 | 830527.46 | 558841.41 | 1361144.668 | 1407782.51 | 910965.24 |
| CAVIN2 | O95810 | 363513.15 | 137504.7 | 170489.69 | 188983.61 | 203181.64 |
| CAVIN3 | Q969G5 | 0 | 0 | 0 | 0 | 0 |
| CAVIN4 | Q5BKX8 | 275593.79 | 0 | 492248.33 | 725605.19 | 429931.86 |
| CBFB | Q13951-2 | 0 | 0 | 0 | 0 | 0 |
| CBLL1 | Q75N03-2 | 0 | 0 | 0 | 0 | 0 |
| CBR1 | P16152 | 196304.48 | 388471.5 | 242633.58 | 270475.25 | 259926.23 |
| CBR3 | O75828 | 0 | 0 | 0 | 0 | 0 |
| CBR4 | Q8N4T8 | 0 | 0 | 0 | 0 | 0 |
| CBSL | P0DN79 | 0 | 0 | 0 | 0 | 0 |
| CBWD6 | Q4V339 | 0 | 0 | 0 | 0 | 0 |
| CBX1 | P83916 | 1035649.25 | 3478510.09 | 1545480.195 | 2280571.8 | 852561.336 |
| CBX2 | Q14781 | 0 | 0 | 0 | 0 | 0 |
| CBX3 | Q13185 | 1218035 | 3036321.77 | 1486730.66 | 2391354.66 | 894979.39 |
| CBX5 | P45973 | 555954.8 | 1644513.22 | 297193.28 | 424040.56 | 418758.31 |
| CBX8 | Q9HC52 | 0 | 0 | 0 | 0 | 0 |
| CC2D1A | Q6P1N0-2 | 0 | 0 | 0 | 0 | 0 |
| CC2D1B | Q5T0F9-2 | 0 | 0 | 0 | 0 | 0 |
| CCAR1 | Q8IX12-2 | 58139.785 | 55573.32 | 44251.234 | 24030.783 | 56266.867 |
| CCAR2 | Q8N163 | 326181.825 | 746419.57 | 206435.18 | 67733.93 | 292133.25 |
| CCDC102A | Q96A19 | 0 | 0 | 0 | 0 | 0 |
| CCDC115 | Q96NT0 | 0 | 0 | 0 | 0 | 0 |
| CCDC124 | Q96CT7 | 0 | 0 | 0 | 0 | 115573.42 |
| CCDC127 | Q96BQ5 | 0 | 0 | 0 | 0 | 0 |
| CCDC134 | Q9H6E4 | 0 | 0 | 0 | 0 | 0 |
| CCDC141 | Q6ZP82-2 | 44070.953 | 0 | 55817.906 | 60085.1 | 56511.402 |

| Gene | ID | s3_32 | s3_33 | s4_41 | s4_42 | s4_43 |
|---|---|---|---|---|---|---|
| CCDC167 | Q9P0B6 | 0 | 0 | 0 | 0 | 0 |
| CCDC22 | O60826 | 0 | 0 | 0 | 0 | 0 |
| CCDC25 | Q86WR0 | 0 | 0 | 0 | 0 | 0 |
| CCDC32 | Q9BV29-2 | 0 | 0 | 0 | 0 | 0 |
| CCDC43 | Q96MW1-2 | 0 | 0 | 0 | 0 | 0 |
| CCDC47 | Q96A33-2 | 83370.05 | 58441.453 | 50611.92 | 65761.08 | 0 |
| CCDC50 | Q8IVM0-2 | 0 | 0 | 0 | 0 | 0 |
| CCDC51 | Q96ER9-2 | 0 | 0 | 0 | 0 | 0 |
| CCDC6 | Q16204 | 80818.13 | 211284.28 | 74626.33 | 0 | 0 |
| CCDC8 | Q9H0W5 | 0 | 0 | 0 | 0 | 0 |
| CCDC80 | Q76M96-2 | 0 | 0 | 0 | 0 | 0 |
| CCDC82 | Q8N4S0 | 0 | 0 | 0 | 0 | 0 |
| CCDC88A | Q3V6T2-2 | 0 | 0 | 0 | 0 | 0 |
| CCDC9 | Q9Y3X0 | 0 | 0 | 0 | 0 | 0 |
| CCDC90B | Q9GZT6-2 | 0 | 0 | 0 | 0 | 0 |
| CCDC97 | Q96F63 | 105041.58 | 0 | 0 | 170440.56 | 97210.49 |
| CCKAR | P32238 | 0 | 0 | 0 | 0 | 0 |
| CCM2 | Q9BSQ5-2 | 0 | 0 | 0 | 0 | 0 |
| CCND2 | P30279 | 0 | 0 | 0 | 0 | 0 |
| CCNL1 | Q9UK58-4 | 0 | 0 | 0 | 0 | 0 |
| CCNL1 | Q9UK58-6 | 0 | 0 | 0 | 0 | 0 |
| CCNY | Q8ND76-2 | 0 | 0 | 0 | 0 | 0 |
| CCNYL1 | Q8N7R7-2 | 0 | 0 | 0 | 0 | 0 |
| CCP110 | O43303-2 | 0 | 0 | 0 | 0 | 0 |
| CCS | O14618 | 0 | 0 | 0 | 0 | 0 |
| CCT2 | P78371 | 1233460.36 | 1074336.959 | 1431118.836 | 1217986.49 | 1174841.9 |
| CCT3 | P49368 | 1174435.37 | 1277231.64 | 1199005.22 | 1120888.486 | 944366.03 |
| CCT4 | P50991 | 818050.75 | 933832.953 | 721380.74 | 513286.86 | 613900.495 |
| CCT5 | P48643 | 1539244.9 | 1034214.736 | 2010528.93 | 1695413.133 | 1466252.984 |
| CCT6A | P40227 | 833502.56 | 965996.23 | 999126.02 | 1117855.14 | 908943.43 |
| CCT7 | Q99832 | 663807.947 | 694583.21 | 620502.66 | 525110.85 | 519582.42 |
| CCT8 | P50990 | 624240.44 | 556961.2 | 501269.4 | 347574.12 | 620370.25 |
| CCT8 | P50990-2 | 0 | 103016.328 | 71761.49 | 52302.637 | 71532.016 |
| CD109 | Q6YHK3 | 202510.05 | 0 | 161829.31 | 0 | 150791.12 |
| CD109 | Q6YHK3-2 | 0 | 0 | 20508.55 | 0 | 0 |
| CD14 | P08571 | 86357.36 | 0 | 0 | 0 | 0 |
| CD163 | Q86VB7-2 | 0 | 0 | 0 | 0 | 0 |
| CD200 | P41217-2 | 0 | 0 | 0 | 0 | 0 |
| CD244 | Q9BZW8-2 | 0 | 0 | 0 | 0 | 0 |
| CD248 | Q9HCU0 | 0 | 0 | 0 | 0 | 0 |
| CD276 | Q5ZPR3-4 | 551812.25 | 1323028.1 | 322579.84 | 0 | 342603.75 |
| CD276 | Q5ZPR3-3 | 0 | 33119.35 | 0 | 0 | 0 |
| CD2AP | Q9Y5K6 | 0 | 0 | 0 | 0 | 0 |

| Gene | ID | s3_32 | s3_33 | s4_41 | s4_42 | s4_43 |
|---|---|---|---|---|---|---|
| CD2BP2 | O95400 | 91919.27 | 147166.47 | 86100.53 | 0 | 90988.37 |
| CD34 | P28906 | 0 | 0 | 0 | 0 | 0 |
| CD34 | P28906-2 | 0 | 0 | 0 | 0 | 0 |
| CD36 | P16671 | 239891.044 | 0 | 312519.164 | 315153.62 | 291892.72 |
| CD36 | P16671-3 | 0 | 0 | 0 | 0 | 0 |
| CD44 | P16070-17 | 0 | 0 | 0 | 0 | 78785.09 |
| CD44 | P16070-10 | 0 | 0 | 0 | 121050.086 | 0 |
| CD47 | Q08722-4 | 0 | 0 | 0 | 0 | 0 |
| CD59 | P13987-2 | 0 | 0 | 0 | 0 | 0 |
| CD5L | O43866 | 0 | 0 | 0 | 0 | 0 |
| CD63 | P08962-2 | 0 | 0 | 0 | 0 | 0 |
| CD68 | P34810-2 | 0 | 0 | 0 | 0 | 0 |
| CD81 | P60033 | 471395.24 | 1095537.41 | 311114.994 | 111916.17 | 0 |
| CD9 | P21926 | 141939.47 | 0 | 0 | 0 | 215362.47 |
| CD93 | Q9NPY3 | 0 | 0 | 0 | 0 | 0 |
| CD99 | P14209-3 | 0 | 0 | 0 | 0 | 0 |
| CD99L2 | Q8TCZ2-2 | 0 | 0 | 0 | 0 | 0 |
| CDA | P32320 | 0 | 0 | 0 | 0 | 0 |
| CDC16 | Q13042-2 | 0 | 0 | 0 | 0 | 0 |
| CDC23 | Q9UJX2-3 | 0 | 0 | 0 | 0 | 0 |
| CDC27 | P30260-2 | 0 | 0 | 0 | 0 | 0 |
| CDC37 | Q16543 | 0 | 380448.56 | 0 | 0 | 0 |
| CDC40 | O60508 | 0 | 31702.332 | 0 | 0 | 0 |
| CDC42 | P60953 | 712639.7 | 806130.655 | 635325.8 | 422117.28 | 410768.4 |
| CDC42BPB | Q9Y5S2 | 0 | 0 | 0 | 0 | 0 |
| CDC42EP1 | Q00587-2 | 0 | 0 | 0 | 0 | 0 |
| CDC42EP2 | O14613 | 0 | 0 | 0 | 0 | 0 |
| CDC42EP4 | Q9H3Q1 | 0 | 0 | 0 | 0 | 0 |
| CDC42EP5 | Q6NZY7 | 0 | 0 | 0 | 0 | 0 |
| CDC5L | Q99459 | 276525.46 | 585430.525 | 204466.83 | 262660.16 | 152069.67 |
| CDC73 | Q6P1J9 | 0 | 0 | 0 | 0 | 0 |
| CDH1 | P12830-2 | 0 | 0 | 0 | 0 | 0 |
| CDH11 | P55287 | 97862.09 | 0 | 0 | 0 | 0 |
| CDH11 | P55287-2 | 0 | 34509.54 | 36033.664 | 0 | 0 |
| CDH13 | P55290-4 | 0 | 0 | 0 | 0 | 0 |
| CDH15 | P55291 | 0 | 0 | 49948.613 | 65016.344 | 0 |
| CDH2 | P19022-2 | 0 | 29804.385 | 0 | 0 | 0 |
| CDH5 | P33151-2 | 0 | 0 | 0 | 0 | 0 |
| CDIPT | O14735-3 | 31967.287 | 31835.23 | 0 | 16503.035 | 0 |
| CDK1 | P06493 | 0 | 0 | 0 | 0 | 0 |
| CDK11B | P21127-10 | 0 | 0 | 0 | 0 | 0 |
| CDK13 | Q14004-2 | 0 | 0 | 0 | 0 | 0 |
| CDK2 | P24941-2 | 0 | 0 | 0 | 0 | 0 |

| Gene | ID | s3_32 | s3_33 | s4_41 | s4_42 | s4_43 |
|---|---|---|---|---|---|---|
| CDK2AP1 | O14519 | 0 | 0 | 0 | 0 | 0 |
| CDK2AP1 | O14519-2 | 0 | 0 | 0 | 0 | 0 |
| CDK5 | Q00535-2 | 0 | 0 | 0 | 0 | 0 |
| CDK5RAP2 | Q96SN8-2 | 0 | 0 | 0 | 0 | 0 |
| CDK5RAP3 | Q96JB5 | 0 | 0 | 0 | 0 | 0 |
| CDK5RAP3 | Q96JB5-2 | 0 | 0 | 0 | 0 | 0 |
| CDK6 | Q00534 | 0 | 0 | 0 | 0 | 0 |
| CDKN1C | P49918-2 | 0 | 122249.7 | 0 | 0 | 0 |
| CDKN2AIP | Q9NXV6 | 0 | 0 | 0 | 0 | 0 |
| CDKN2AIPNL | Q96HQ2 | 0 | 0 | 0 | 0 | 0 |
| CDNF | Q49AH0-2 | 0 | 0 | 0 | 0 | 0 |
| CDON | Q4KMG0-2 | 0 | 0 | 0 | 0 | 0 |
| CDS2 | O95674 | 0 | 0 | 0 | 0 | 0 |
| CDSN | Q15517 | 0 | 0 | 0 | 0 | 0 |
| CDV3 | Q9UKY7-2 | 0 | 0 | 0 | 148516.47 | 0 |
| CDYL | Q9Y232-2 | 0 | 0 | 0 | 0 | 0 |
| CEACAM8 | P31997 | 0 | 0 | 0 | 0 | 0 |
| CEBPZ | Q03701 | 0 | 0 | 0 | 0 | 0 |
| CEFIP | Q711Q0 | 0 | 0 | 0 | 0 | 0 |
| CELF1 | Q92879-4 | 116419.11 | 0 | 0 | 0 | 130207.78 |
| CELF1 | Q92879-2 | 0 | 0 | 0 | 0 | 0 |
| CELF2 | O95319-2 | 0 | 172046.61 | 0 | 0 | 0 |
| CEMIP2 | Q9UHN6-2 | 0 | 0 | 0 | 0 | 0 |
| CENPC | Q03188-2 | 0 | 0 | 0 | 0 | 0 |
| CENPC | Q03188 | 0 | 0 | 0 | 0 | 0 |
| CENPP | Q6IPU0 | 0 | 0 | 0 | 0 | 0 |
| CENPV | Q7Z7K6 | 0 | 0 | 0 | 0 | 0 |
| CENPV | Q7Z7K6-3 | 0 | 0 | 0 | 0 | 0 |
| CEP135 | Q66GS9 | 0 | 0 | 0 | 0 | 0 |
| CEP170 | Q5SW79-2 | 0 | 0 | 0 | 0 | 0 |
| CEP170 | Q5SW79-3 | 26886.79 | 55283.098 | 0 | 0 | 43326.504 |
| CEP192 | Q8TEP8-1 | 0 | 0 | 0 | 0 | 0 |
| CEP250 | Q9BV73 | 0 | 0 | 0 | 0 | 0 |
| CEP41 | Q9BYV8 | 0 | 0 | 0 | 0 | 0 |
| CEP43 | O95684-2 | 0 | 0 | 0 | 0 | 0 |
| CEP97 | Q8IW35-2 | 0 | 31195.29 | 0 | 0 | 0 |
| CEPT1 | Q9Y6K0 | 0 | 0 | 0 | 0 | 0 |
| CERS2 | Q96G23 | 0 | 40844.348 | 0 | 0 | 0 |
| CERS4 | Q9HA82 | 0 | 0 | 0 | 0 | 0 |
| CERS6 | Q6ZMG9-2 | 44780.934 | 45475.77 | 52050.64 | 0 | 0 |
| CERT1 | Q9Y5P4-2 | 0 | 0 | 0 | 0 | 0 |
| CES1 | P23141-2 | 0 | 0 | 0 | 0 | 0 |
| CES2 | O00748-4 | 0 | 0 | 0 | 0 | 0 |

| Gene | ID | s3_32 | s3_33 | s4_41 | s4_42 | s4_43 |
|---|---|---|---|---|---|---|
| CES4A | Q5XG92-2 | 0 | 0 | 0 | 0 | 0 |
| CETN2 | P41208 | 177726.08 | 0 | 0 | 0 | 0 |
| CFAP20 | Q9Y6A4 | 0 | 0 | 0 | 0 | 0 |
| CFAP298 | P57076 | 0 | 0 | 0 | 0 | 0 |
| CFAP36 | Q96G28-2 | 0 | 0 | 0 | 0 | 0 |
| CFB | P00751 | 159147.34 | 0 | 169791.75 | 0 | 157096.83 |
| CFD | P00746 | 0 | 0 | 0 | 0 | 0 |
| CFDP1 | Q9UEE9 | 0 | 0 | 0 | 0 | 0 |
| CFH | P08603 | 173590.55 | 0 | 145700.47 | 268604.7 | 142055.95 |
| CFHR1 | Q03591 | 0 | 0 | 0 | 0 | 82737.92 |
| CFI | P05156 | 388406.44 | 0 | 0 | 0 | 0 |
| CFL1 | P23528 | 6215952.1 | 5404802.86 | 10563240.6 | 16525087.59 | 7841872.208 |
| CFL2 | Q9Y281 | 5099410 | 2868799.234 | 10732545.03 | 19024420.56 | 8582235.18 |
| CFL2 | Q9Y281-3 | 0 | 0 | 0 | 0 | 0 |
| CFP | P27918 | 0 | 0 | 0 | 0 | 0 |
| CGGBP1 | Q9UFW8 | 0 | 0 | 0 | 0 | 0 |
| CHAD | O15335 | 0 | 140391.39 | 0 | 0 | 0 |
| CHADL | Q6NUI6-2 | 0 | 81792.307 | 0 | 0 | 0 |
| CHAF1A | Q13111-3 | 0 | 0 | 0 | 0 | 0 |
| CHAF1A | Q13111 | 0 | 0 | 0 | 0 | 0 |
| CHAF1B | Q13112 | 0 | 0 | 0 | 0 | 0 |
| CHAMP1 | Q96JM3 | 0 | 0 | 0 | 0 | 0 |
| CHCHD10 | Q8WYQ3 | 0 | 0 | 0 | 0 | 0 |
| CHCHD2 | Q9Y6H1 | 0 | 0 | 0 | 0 | 0 |
| CHCHD2P9 | Q5T1J5 | 0 | 0 | 0 | 0 | 0 |
| CHCHD3 | Q9NX63 | 86782.41 | 86965.625 | 68633.62 | 71743.516 | 69506.516 |
| CHCHD6 | Q9BRQ6 | 0 | 0 | 0 | 0 | 0 |
| CHD3 | Q12873-2 | 200454.006 | 80979.02 | 60383.996 | 0 | 0 |
| CHD4 | Q14839-2 | 186821.586 | 251618.982 | 156069.727 | 0 | 110219.27 |
| CHD8 | Q9HCK8-2 | 0 | 0 | 0 | 0 | 0 |
| CHDH | Q8NE62 | 0 | 0 | 0 | 0 | 0 |
| CHERP | Q8IWX8 | 0 | 76781.266 | 0 | 0 | 0 |
| CHID1 | Q9BWS9-2 | 0 | 0 | 0 | 0 | 0 |
| CHIT1 | Q13231-2 | 0 | 0 | 0 | 0 | 0 |
| CHKB | Q9Y259 | 0 | 0 | 0 | 0 | 0 |
| CHMP2A | O43633 | 0 | 0 | 0 | 0 | 0 |
| CHMP2B | Q9UQN3-2 | 0 | 0 | 0 | 0 | 0 |
| CHMP3 | Q9Y3E7-2 | 0 | 0 | 0 | 458259.88 | 1527385.1 |
| CHMP4A | Q9BY43-2 | 0 | 0 | 0 | 187130.73 | 0 |
| CHMP4B | Q9H444 | 209487.003 | 363330.3 | 135536.22 | 354850.63 | 104587.14 |
| CHMP5 | Q9NZZ3 | 97817.15 | 269746.66 | 0 | 0 | 57550.83 |
| CHMP6 | Q96FZ7 | 0 | 0 | 0 | 0 | 0 |
| CHMP7 | Q8WUX9 | 0 | 0 | 0 | 0 | 0 |

| Gene | ID | s3_32 | s3_33 | s4_41 | s4_42 | s4_43 |
|---|---|---|---|---|---|---|
| CHN1 | P15882-3 | 0 | 0 | 0 | 0 | 0 |
| CHORDC1 | Q9UHD1 | 96329.234 | 113548.2 | 0 | 0 | 133046.66 |
| CHP1 | Q99653 | 115617.9 | 44797.453 | 0 | 0 | 121156.336 |
| CHRAC1 | Q9NRG0 | 0 | 0 | 0 | 0 | 0 |
| CHST14 | Q8NCH0 | 0 | 0 | 0 | 0 | 0 |
| CHST3 | Q7LGC8 | 0 | 0 | 0 | 0 | 0 |
| CHST9 | Q7L1S5 | 0 | 0 | 0 | 0 | 0 |
| CHSY1 | Q86X52 | 0 | 0 | 0 | 0 | 0 |
| CHTOP | Q9Y3Y2-3 | 53773.824 | 47541.926 | 78002.555 | 70341.22 | 67601.94 |
| CIAO1 | O76071 | 0 | 0 | 0 | 0 | 0 |
| CIAO2A | Q9H5X1 | 0 | 0 | 0 | 0 | 0 |
| CIAO2B | Q9Y3D0 | 0 | 0 | 0 | 0 | 0 |
| CIAO3 | Q9H6Q4-3 | 0 | 0 | 0 | 0 | 0 |
| CIAPIN1 | Q6FI81-3 | 107061.48 | 0 | 0 | 0 | 138786.03 |
| CIC | Q96RK0 | 0 | 0 | 0 | 0 | 0 |
| CILP | O75339 | 0 | 0 | 0 | 0 | 0 |
| CILP2 | Q8IUL8 | 0 | 96603.164 | 159663.73 | 54175.273 | 0 |
| CIRBP | Q14011 | 1387244.9 | 1525273.83 | 1336836.1 | 2388177.5 | 1416420.2 |
| CIRBP | Q14011-2 | 0 | 0 | 0 | 0 | 0 |
| CISD1 | Q9NZ45 | 0 | 0 | 0 | 0 | 0 |
| CISD2 | Q8N5K1 | 0 | 0 | 0 | 0 | 0 |
| CIZ1 | Q9ULV3-5 | 0 | 0 | 0 | 0 | 0 |
| CKAP4 | Q07065 | 1134083.49 | 2200904.83 | 908048.75 | 819140.3 | 815121.8 |
| CKAP5 | Q14008-2 | 84693.98 | 22745.75 | 0 | 0 | 90905.3 |
| CKB | P12277 | 32418854 | 49640373.81 | 75755861.64 | 83113866.6 | 52599137.75 |
| CKM | P06732 | 13292992.16 | 9561722.2 | 42300473.81 | 44580312.68 | 34501767.05 |
| CKMT1A | P12532-2 | 0 | 0 | 0 | 0 | 0 |
| CKMT2 | P17540 | 352987.3 | 1145749.8 | 477033.66 | 840385.4 | 377208.12 |
| CLASP1 | Q7Z460 | 139105.6 | 0 | 200838.64 | 0 | 205123.05 |
| CLASP1 | Q7Z460-5 | 29191.316 | 37834.05 | 0 | 21598.611 | 0 |
| CLASP2 | O75122 | 0 | 0 | 0 | 0 | 0 |
| CLASP2 | O75122-3 | 32799.348 | 35802.805 | 0 | 0 | 0 |
| CLC | Q05315 | 0 | 0 | 0 | 0 | 0 |
| CLCC1 | Q96S66-2 | 0 | 0 | 0 | 0 | 0 |
| CLCN5 | P51795-2 | 0 | 0 | 35071.914 | 0 | 0 |
| CLCN6 | P51797-5 | 0 | 0 | 0 | 0 | 0 |
| CLDND1 | Q9NY35-2 | 0 | 0 | 0 | 0 | 0 |
| CLEC3B | P05452 | 0 | 0 | 154209.3 | 305905.75 | 0 |
| CLGN | O14967 | 0 | 0 | 0 | 0 | 0 |
| CLIC1 | O00299 | 969871.9 | 1674414.05 | 771021.06 | 804081.4 | 837467.94 |
| CLIC3 | O95833 | 0 | 0 | 0 | 0 | 0 |
| CLIC4 | Q9Y696 | 693360.44 | 579431.6 | 598685.7 | 587878.94 | 792739.2 |
| CLIC5 | Q9NZA1-2 | 0 | 0 | 0 | 0 | 0 |

| Gene | ID | s3_32 | s3_33 | s4_41 | s4_42 | s4_43 |
|---|---|---|---|---|---|---|
| CLINT1 | Q14677-3 | 74392.555 | 59860.027 | 0 | 0 | 0 |
| CLIP1 | P30622-1 | 0 | 0 | 0 | 0 | 0 |
| CLIP2 | Q9UDT6-2 | 0 | 0 | 0 | 0 | 0 |
| CLMP | Q9H6B4 | 0 | 0 | 0 | 0 | 0 |
| CLN6 | Q9NWW5 | 0 | 0 | 0 | 0 | 0 |
| CLNS1A | P54105 | 90631.16 | 0 | 103755.945 | 292886.4 | 124781.35 |
| CLPB | Q9H078-2 | 0 | 0 | 0 | 0 | 0 |
| CLPP | Q16740 | 0 | 0 | 0 | 0 | 0 |
| CLPTM1 | O96005-3 | 0 | 28316.53 | 0 | 0 | 0 |
| CLPTM1L | Q96KA5-2 | 41826.84 | 40390.617 | 41800.664 | 0 | 0 |
| CLPX | O76031 | 0 | 0 | 0 | 0 | 0 |
| CLSTN1 | O94985-2 | 71400.15 | 0 | 0 | 0 | 0 |
| CLTA | P09496-3 | 0 | 0 | 0 | 0 | 0 |
| CLTB | P09497-2 | 0 | 0 | 0 | 0 | 0 |
| CLTC | Q00610-2 | 1081605.58 | 851942.367 | 1048677.88 | 546722.47 | 939042.82 |
| CLU | P10909-2 | 406821.28 | 286504.824 | 292846.462 | 544550.66 | 310138.854 |
| CLUH | O75153 | 0 | 0 | 0 | 0 | 0 |
| CLYBL | Q8N0X4 | 0 | 0 | 0 | 0 | 0 |
| CMA1 | P23946 | 0 | 0 | 0 | 0 | 0 |
| CMAS | Q8NFW8 | 0 | 0 | 0 | 0 | 0 |
| CMBL | Q96DG6 | 0 | 0 | 205206.3 | 0 | 168413.48 |
| CMC1 | Q7Z7K0 | 0 | 0 | 0 | 0 | 0 |
| CMPK1 | P30085-3 | 316801.4 | 258337.2 | 646146.75 | 786640.25 | 440712.28 |
| CMSS1 | Q9BQ75-2 | 0 | 0 | 0 | 0 | 0 |
| CMTR1 | Q8N1G2 | 0 | 0 | 0 | 0 | 0 |
| CMYA5 | Q8N3K9 | 0 | 0 | 41339.55 | 66450.66 | 55569.387 |
| CNBP | P62633-2 | 0 | 0 | 184912.98 | 0 | 0 |
| CNBP | P62633-4 | 0 | 0 | 187333.84 | 0 | 0 |
| CNDP2 | Q96KP4 | 948812.94 | 765776.8 | 933322 | 892305.56 | 578990.2 |
| CNDP2 | Q96KP4-2 | 0 | 0 | 0 | 0 | 0 |
| CNIH1 | O95406 | 30290.277 | 0 | 0 | 0 | 0 |
| CNIH4 | Q9P003 | 0 | 0 | 0 | 0 | 0 |
| CNMD | O75829-2 | 0 | 532275.473 | 0 | 0 | 0 |
| CNN1 | P51911 | 0 | 0 | 0 | 0 | 91006.428 |
| CNN1 | P51911-2 | 0 | 0 | 0 | 0 | 0 |
| CNN2 | Q99439 | 0 | 120759.023 | 0 | 0 | 75973.287 |
| CNN3 | Q15417 | 749066.18 | 1165719.92 | 523839.926 | 701011.825 | 678249.87 |
| CNNM3 | Q8NE01-2 | 0 | 0 | 0 | 0 | 0 |
| CNOT1 | A5YKK6 | 0 | 0 | 0 | 0 | 0 |
| CNOT1 | A5YKK6-2 | 46282.164 | 51292.242 | 0 | 35189.344 | 38725.504 |
| CNOT10 | Q9H9A5-2 | 0 | 0 | 0 | 0 | 0 |
| CNOT11 | Q9UKZ1 | 0 | 0 | 0 | 0 | 0 |
| CNOT2 | Q9NZN8-5 | 0 | 0 | 0 | 0 | 0 |

| Gene | ID | s3_32 | s3_33 | s4_41 | s4_42 | s4_43 |
|---|---|---|---|---|---|---|
| CNOT2 | Q9NZN8-4 | 0 | 0 | 0 | 0 | 0 |
| CNOT3 | O75175 | 0 | 39448.63 | 0 | 0 | 0 |
| CNOT4 | O95628-10 | 0 | 0 | 0 | 0 | 0 |
| CNOT7 | Q9UIV1-2 | 0 | 0 | 0 | 0 | 0 |
| CNOT9 | Q92600-2 | 0 | 0 | 0 | 0 | 0 |
| CNP | P09543-2 | 150067.1 | 0 | 0 | 0 | 134666.11 |
| CNPY2 | Q9Y2B0 | 0 | 439907.34 | 0 | 0 | 0 |
| CNPY3 | Q9BT09 | 0 | 0 | 0 | 0 | 0 |
| CNPY4 | Q8N129 | 0 | 0 | 0 | 0 | 0 |
| CNRIP1 | Q96F85-2 | 0 | 0 | 0 | 0 | 0 |
| CNTFR | P26992 | 36087.79 | 29919.438 | 37266.02 | 0 | 0 |
| CNTN1 | Q12860-2 | 86232.03 | 0 | 0 | 0 | 0 |
| CNTN2 | Q02246 | 0 | 0 | 0 | 0 | 0 |
| CNTNAP1 | P78357 | 0 | 0 | 0 | 0 | 0 |
| COA3 | Q9Y2R0 | 0 | 0 | 0 | 0 | 0 |
| COASY | Q13057-2 | 0 | 0 | 0 | 0 | 0 |
| COBL | O75128-2 | 174067.27 | 0 | 470919.6 | 619743.81 | 452802.43 |
| COG1 | Q8WTW3 | 0 | 0 | 0 | 0 | 0 |
| COG2 | Q14746-2 | 0 | 0 | 0 | 0 | 0 |
| COG3 | Q96JB2-2 | 0 | 0 | 0 | 0 | 0 |
| COG3 | Q96JB2 | 0 | 0 | 0 | 0 | 0 |
| COG4 | Q9H9E3 | 0 | 0 | 0 | 0 | 0 |
| COG5 | Q9UP83-2 | 0 | 0 | 0 | 0 | 0 |
| COG6 | Q9Y2V7-2 | 0 | 0 | 0 | 0 | 0 |
| COG8 | Q96MW5 | 0 | 0 | 0 | 0 | 0 |
| COIL | P38432 | 0 | 0 | 0 | 0 | 0 |
| COL11A1 | P12107-2 | 0 | 539220.1 | 0 | 0 | 0 |
| COL11A1 | P12107-3 | 100018.83 | 165613.346 | 69625.97 | 279664.9 | 114667.01 |
| COL11A2 | P13942-2 | 115421.37 | 3007823.7 | 0 | 0 | 54897.562 |
| COL11A2 | P13942-8 | 0 | 51426.95 | 0 | 259326.95 | 0 |
| COL12A1 | Q99715 | 1405633.59 | 1831113.82 | 1184092.84 | 1464152.39 | 1590553.79 |
| COL14A1 | Q05707-2 | 360153.38 | 582848.9 | 228673.92 | 288255.28 | 399088.06 |
| COL14A1 | Q05707 | 365294.62 | 646430.46 | 550276.73 | 617428.32 | 711394.18 |
| COL15A1 | P39059 | 155411.56 | 463417.592 | 120332.985 | 185235.136 | 196037.57 |
| COL16A1 | Q07092-2 | 0 | 0 | 0 | 0 | 0 |
| COL16A1 | Q07092 | 0 | 0 | 0 | 566799.9 | 0 |
| COL18A1 | P39060-1 | 236197.74 | 156125.31 | 146588.862 | 101232.52 | 176875.115 |
| COL19A1 | Q14993 | 0 | 0 | 0 | 0 | 0 |
| COL1A1 | P02452 | 2800999.32 | 1664069.33 | 673482.87 | 11726164.38 | 2180333.92 |
| COL1A2 | P08123 | 4828055.25 | 2197809.7 | 2263458.7 | 14235074.97 | 2807873.93 |
| COL21A1 | Q96P44-3 | 243226.89 | 252049.51 | 307104.38 | 187540.035 | 240119.85 |
| COL22A1 | Q8NFW1-2 | 0 | 34394.17 | 61599.496 | 0 | 0 |
| COL26A1 | Q96A83-2 | 0 | 103052.968 | 0 | 0 | 0 |

| Gene | ID | s3_32 | s3_33 | s4_41 | s4_42 | s4_43 |
|---|---|---|---|---|---|---|
| COL27A1 | Q8IZC6 | 0 | 0 | 0 | 0 | 0 |
| COL2A1 | P02458 | 129101.544 | 1103196.11 | 181492.254 | 2662126.305 | 111384.18 |
| COL3A1 | P02461 | 1144881.334 | 977590.496 | 238864.01 | 5519056.527 | 476713.07 |
| COL4A1 | P02462 | 220341.31 | 131319.715 | 288803.36 | 268843.58 | 205553.456 |
| COL4A2 | P08572 | 192228.727 | 166933.114 | 262000.64 | 224820.305 | 214211.53 |
| COL4A6 | Q14031-2 | 0 | 0 | 0 | 0 | 0 |
| COL5A1 | P20908 | 899429.144 | 464183.788 | 778626.1 | 829378.12 | 790955.38 |
| COL5A2 | P05997 | 350518.31 | 708810.33 | 371846.35 | 344657.66 | 205282.62 |
| COL5A3 | P25940 | 245097.77 | 39124.574 | 47937.863 | 687055.92 | 268310.663 |
| COL6A1 | P12109 | 1130589.58 | 891637.84 | 1187756.94 | 1230787.96 | 1408011.75 |
| COL6A2 | P12110 | 974939.25 | 861676.72 | 948460.18 | 716393.54 | 914375.39 |
| COL6A2 | P12110-2 | 643865.3 | 523097.16 | 504444.84 | 545892.75 | 601597.5 |
| COL6A3 | P12111-2 | 251451.2 | 306531.97 | 227564 | 247098.52 | 264777.06 |
| COL6A3 | P12111 | 1060644.19 | 1014180.31 | 1117782.37 | 1220955.04 | 1314006.6 |
| COL6A6 | A6NMZ7 | 907939.53 | 404895.89 | 1090831.57 | 706281.39 | 1253667.97 |
| COL7A1 | Q02388-2 | 41878.555 | 0 | 0 | 0 | 0 |
| COL8A2 | P25067 | 0 | 0 | 0 | 0 | 0 |
| COL9A1 | P20849 | 0 | 2060323.02 | 30560.465 | 0 | 0 |
| COL9A2 | Q14055 | 0 | 1549775.24 | 0 | 0 | 0 |
| COL9A3 | Q14050 | 0 | 1392883.12 | 0 | 0 | 0 |
| COLEC12 | Q5KU26 | 0 | 0 | 0 | 0 | 0 |
| COLGALT1 | Q8NBJ5 | 175196.75 | 186247.02 | 0 | 0 | 0 |
| COLGALT2 | Q8IYK4 | 0 | 0 | 0 | 0 | 0 |
| COMMD1 | Q8N668 | 0 | 0 | 0 | 0 | 96872.125 |
| COMMD10 | Q9Y6G5 | 0 | 0 | 0 | 0 | 0 |
| COMMD2 | Q86X83-2 | 120220.81 | 0 | 130944.19 | 0 | 148880.47 |
| COMMD3 | Q9UBI1 | 0 | 0 | 0 | 0 | 0 |
| COMMD4 | Q9H0A8 | 88514.87 | 0 | 0 | 0 | 0 |
| COMMD6 | Q7Z4G1-2 | 0 | 0 | 0 | 0 | 0 |
| COMMD7 | Q86VX2-2 | 75140.99 | 0 | 0 | 0 | 101112.01 |
| COMMD8 | Q9NX08 | 0 | 0 | 0 | 0 | 0 |
| COMMD9 | Q9P000 | 91023.93 | 0 | 124346.96 | 186823.56 | 0 |
| COMP | P49747 | 136454.89 | 95134.1 | 217798.032 | 315020.94 | 155859.36 |
| COMP | P49747-2 | 0 | 27786.584 | 0 | 0 | 0 |
| COMT | P21964-2 | 366236.87 | 73179.62 | 394177.17 | 454212.75 | 575939.45 |
| COPA | P53621-2 | 584309.8 | 1005978.523 | 435630 | 299382.316 | 473697.77 |
| COPB1 | P53618 | 662632.57 | 543387.812 | 633485.583 | 339407.257 | 515063.395 |
| COPB2 | P35606 | 747899.655 | 1002141.49 | 701701.84 | 411087.28 | 671471.94 |
| COPB2 | P35606-2 | 0 | 32567.447 | 0 | 0 | 0 |
| COPE | O14579 | 218650.53 | 814273.31 | 187515.39 | 0 | 284203.03 |
| COPE | O14579-2 | 0 | 0 | 0 | 0 | 0 |
| COPG1 | Q9Y678 | 488167.462 | 1043908.045 | 425766.99 | 350550.87 | 478086.876 |
| COPG2 | Q9UBF2 | 359882.8 | 948446.2 | 561998.08 | 0 | 388839.2 |

| Gene | ID | s3_32 | s3_33 | s4_41 | s4_42 | s4_43 |
| --- | --- | --- | --- | --- | --- | --- |
| COPG2 | Q9UBF2-2 | 0 | 36251.48 | 0 | 0 | 0 |
| COPS2 | P61201-2 | 0 | 100158.52 | 0 | 0 | 0 |
| COPS3 | Q9UNS2 | 348037.93 | 304928.854 | 405854.44 | 0 | 159765.06 |
| COPS4 | Q9BT78 | 246481.6 | 480009.4 | 296087.38 | 412349.7 | 305558.6 |
| COPS4 | Q9BT78-2 | 0 | 0 | 0 | 0 | 0 |
| COPS5 | Q92905 | 81668.69 | 148505.55 | 178356.45 | 214341.92 | 103879.95 |
| COPS6 | Q7L5N1 | 134743.53 | 149828.31 | 209014.42 | 286836.47 | 142041.69 |
| COPS7A | Q9UBW8 | 0 | 0 | 211682.626 | 259858.84 | 130848.66 |
| COPS7B | Q9H9Q2 | 0 | 0 | 0 | 0 | 0 |
| COPS8 | Q99627 | 130274.83 | 0 | 215807.48 | 280958.34 | 168534.77 |
| COPZ1 | P61923 | 177912.14 | 409651.78 | 0 | 0 | 0 |
| COPZ1 | P61923-4 | 0 | 0 | 0 | 0 | 0 |
| COPZ2 | Q9P299 | 0 | 0 | 0 | 0 | 0 |
| COQ10A | Q96MF6-2 | 0 | 0 | 0 | 0 | 0 |
| COQ3 | Q9NZJ6 | 0 | 0 | 0 | 0 | 0 |
| COQ5 | Q5HYK3 | 0 | 0 | 0 | 0 | 88335.4 |
| COQ6 | Q9Y2Z9-3 | 0 | 0 | 0 | 0 | 0 |
| COQ7 | Q99807-2 | 0 | 0 | 0 | 0 | 0 |
| COQ8A | Q8NI60 | 0 | 0 | 0 | 0 | 0 |
| COQ9 | O75208 | 89905.63 | 148003.5 | 140847.98 | 282325.1 | 87377.05 |
| CORO1A | P31146 | 139809.73 | 0 | 0 | 0 | 138164.89 |
| CORO1B | Q9BR76 | 211434.72 | 231626.14 | 213988.33 | 0 | 141983.89 |
| CORO1C | Q9ULV4-2 | 1150059.5 | 765744.73 | 930958.56 | 864583.44 | 799977.2 |
| CORO6 | Q6QEF8-3 | 0 | 0 | 214612.25 | 0 | 113183.734 |
| CORO6 | Q6QEF8-5 | 0 | 0 | 0 | 0 | 0 |
| CORO7 | P57737-3 | 278315.338 | 79422.1 | 282276 | 246193.55 | 183213.66 |
| COTL1 | Q14019 | 420816.34 | 1230110.6 | 243181.55 | 0 | 0 |
| COX11 | Q9Y6N1 | 0 | 0 | 0 | 0 | 0 |
| COX11 | Q9Y6N1-2 | 0 | 0 | 0 | 0 | 0 |
| COX17 | Q14061 | 0 | 0 | 0 | 0 | 0 |
| COX20 | Q5RI15-2 | 0 | 0 | 0 | 0 | 0 |
| COX4I1 | P13073 | 0 | 81660.77 | 0 | 48703.363 | 0 |
| COX5A | P20674 | 191976.39 | 270691.97 | 136868.42 | 154022.874 | 137031.08 |
| COX5B | P10606 | 0 | 291602.97 | 210111.23 | 253033.997 | 301026.28 |
| COX6A1 | P12074 | 0 | 80709.766 | 0 | 0 | 0 |
| COX6A2 | Q02221 | 0 | 0 | 0 | 0 | 0 |
| COX6B1 | P14854 | 44920.027 | 61988.09 | 54503.516 | 0 | 0 |
| COX6C | P09669 | 0 | 0 | 0 | 0 | 0 |
| COX7A1 | P24310 | 0 | 0 | 0 | 0 | 0 |
| COX7A2 | P14406 | 0 | 0 | 0 | 0 | 0 |
| COX7A2L | O14548 | 0 | 0 | 0 | 0 | 0 |
| COX7C | P15954 | 0 | 0 | 0 | 0 | 0 |
| CP | P00450 | 0 | 0 | 0 | 0 | 0 |

| Gene | ID | s3_32 | s3_33 | s4_41 | s4_42 | s4_43 |
| --- | --- | --- | --- | --- | --- | --- |
| CPA3 | P15088 | 0 | 0 | 0 | 0 | 0 |
| CPE | P16870-2 | 0 | 0 | 0 | 0 | 0 |
| CPEB3 | Q8NE35-2 | 0 | 0 | 0 | 0 | 0 |
| CPM | P14384 | 0 | 0 | 0 | 0 | 0 |
| CPN1 | P15169 | 0 | 0 | 0 | 0 | 0 |
| CPN2 | P22792 | 0 | 0 | 0 | 0 | 0 |
| CPNE1 | Q99829 | 405563.78 | 562266.94 | 245701.78 | 326399.34 | 320428.28 |
| CPNE2 | Q96FN4 | 0 | 0 | 0 | 0 | 0 |
| CPNE2 | Q96FN4-2 | 0 | 0 | 0 | 0 | 0 |
| CPNE3 | O75131 | 247104.31 | 299173.6 | 0 | 0 | 303859.12 |
| CPNE8 | Q86YQ8 | 0 | 0 | 0 | 0 | 0 |
| CPOX | P36551 | 0 | 0 | 0 | 0 | 0 |
| CPPED1 | Q9BRF8 | 136375.61 | 0 | 148126.3 | 273777.56 | 100011.445 |
| CPQ | Q9Y646 | 69111.805 | 0 | 0 | 0 | 0 |
| CPSF1 | Q10570 | 0 | 51660.24 | 0 | 0 | 0 |
| CPSF2 | Q9P2I0 | 0 | 44306.258 | 0 | 0 | 0 |
| CPSF3 | Q9UKF6 | 0 | 0 | 0 | 0 | 0 |
| CPSF4 | O95639-2 | 0 | 0 | 0 | 0 | 0 |
| CPSF6 | Q16630-2 | 246925.585 | 482498.3 | 141396.25 | 50007.38 | 212392.98 |
| CPSF7 | Q8N684-2 | 0 | 31556.791 | 85893.94 | 64455.156 | 92581.17 |
| CPT1A | P50416-2 | 0 | 0 | 0 | 0 | 0 |
| CPT1B | Q92523 | 0 | 0 | 29128.201 | 0 | 0 |
| CPT2 | P23786 | 0 | 0 | 0 | 0 | 0 |
| CPXM1 | Q96SM3 | 111809.89 | 152406.84 | 0 | 0 | 107014.805 |
| CPXM2 | Q8N436 | 0 | 0 | 0 | 0 | 0 |
| CRABP1 | P29762 | 1190935 | 1182832.4 | 0 | 0 | 526481.4 |
| CRABP2 | P29373 | 368127.78 | 304106.38 | 436079.2 | 306044.88 | 823158.8 |
| CRACD | Q6ZU35 | 0 | 0 | 0 | 0 | 0 |
| CRADD | P78560 | 0 | 0 | 0 | 0 | 0 |
| CRAT | P43155-2 | 0 | 0 | 0 | 179787.36 | 99027.09 |
| CRAT | P43155-3 | 0 | 0 | 0 | 0 | 0 |
| CRBN | Q96SW2-2 | 0 | 0 | 0 | 0 | 0 |
| CREB1 | P16220 | 51370.426 | 0 | 0 | 0 | 0 |
| CREB1 | P16220-2 | 0 | 0 | 0 | 0 | 0 |
| CREB5 | Q02930-2 | 0 | 0 | 0 | 0 | 0 |
| CREBBP | Q92793 | 0 | 0 | 0 | 0 | 0 |
| CREBBP | Q92793-2 | 0 | 0 | 0 | 0 | 0 |
| CREG1 | O75629 | 0 | 0 | 0 | 0 | 0 |
| CRELD1 | Q96HD1-2 | 0 | 0 | 0 | 0 | 0 |
| CRELD1 | Q96HD1 | 0 | 0 | 0 | 0 | 0 |
| CRELD2 | Q6UXH1-4 | 0 | 0 | 0 | 0 | 0 |
| CRIP1 | P50238 | 0 | 0 | 0 | 0 | 0 |
| CRIP2 | P52943-2 | 815380.7 | 883892.44 | 1750616.6 | 1510579.4 | 945888.6 |

| Gene | ID | s3_32 | s3_33 | s4_41 | s4_42 | s4_43 |
|---|---|---|---|---|---|---|
| CRK | P46108 | 220250.11 | 380138.78 | 243469.25 | 345354.22 | 170828.6 |
| CRKL | P46109 | 392933.1 | 515690.76 | 496060.44 | 805669.367 | 400350.372 |
| CRMP1 | Q14194-2 | 199049.55 | 347350.03 | 140776.58 | 0 | 125673.18 |
| CRNKL1 | Q9BZJ0-2 | 0 | 0 | 0 | 0 | 0 |
| CRNN | Q9UBG3 | 0 | 0 | 0 | 0 | 0 |
| CROCC | Q5TZA2 | 0 | 36150.59 | 0 | 50640.562 | 0 |
| CROCC | Q5TZA2-2 | 0 | 0 | 0 | 0 | 0 |
| CRTAP | O75718 | 70232.55 | 611465.42 | 0 | 69479.38 | 90192.266 |
| CRTC3 | Q6UUV7-3 | 47011.95 | 25091.414 | 0 | 0 | 0 |
| CRYAB | P02511 | 3626663.925 | 2403909.266 | 5486355.72 | 3487232.552 | 5805628.4 |
| CRYBG1 | Q9Y4K1 | 0 | 0 | 0 | 0 | 0 |
| CRYBG3 | Q68DQ2 | 0 | 0 | 0 | 0 | 0 |
| CRYL1 | Q9Y2S2 | 184397.69 | 0 | 302713.62 | 0 | 159323.48 |
| CRYM | Q14894 | 0 | 0 | 0 | 0 | 0 |
| CRYZ | Q08257 | 273771.7 | 965542.56 | 375195.97 | 584575.1 | 228465.17 |
| CRYZ | Q08257-3 | 0 | 0 | 0 | 0 | 0 |
| CRYZL1 | O95825 | 0 | 0 | 0 | 0 | 0 |
| CS | O75390 | 302648.3 | 739798.2 | 385231.88 | 391558.44 | 338309.1 |
| CSDE1 | O75534-4 | 622451.44 | 1139381.4 | 867363.2 | 1010921.25 | 745984.9 |
| CSDE1 | O75534-2 | 0 | 45900.82 | 41063.184 | 44747.86 | 46489.65 |
| CSE1L | P55060-3 | 472449.16 | 385072.977 | 472836.11 | 0 | 403246.03 |
| CSGALNACT2 | Q8N6G5-2 | 0 | 0 | 0 | 0 | 0 |
| CSK | P41240 | 70597 | 0 | 0 | 0 | 105382.62 |
| CSN1S1 | P02662 | 0 | 0 | 0 | 747313.75 | 0 |
| CSN1S2 | P02663 | 0 | 0 | 0 | 0 | 0 |
| CSN2 | P02666 | 0 | 0 | 0 | 701037.1 | 0 |
| CSN3 | P02668 | 0 | 0 | 0 | 0 | 0 |
| CSNK1A1 | P48729-3 | 66132.4 | 0 | 0 | 0 | 0 |
| CSNK1D | P48730-2 | 0 | 0 | 0 | 0 | 0 |
| CSNK2A1 | P68400 | 342341.28 | 546157.06 | 422888.2 | 409141.47 | 420221.53 |
| CSNK2A2 | P19784 | 139439.69 | 210468.33 | 151043.11 | 0 | 150782.38 |
| CSNK2B | P67870 | 166096.81 | 403546.6 | 213093.36 | 0 | 224589.95 |
| CSPG4 | Q6UVK1 | 315374.37 | 661291.677 | 461498.793 | 500051.26 | 408159.71 |
| CSRP1 | P21291 | 63788.574 | 409240.66 | 0 | 0 | 54513.363 |
| CSRP2 | Q16527 | 0 | 0 | 0 | 0 | 0 |
| CSRP3 | P50461 | 201397.48 | 0 | 802747.43 | 1355263.51 | 586543.3 |
| CST3 | P01034 | 0 | 0 | 0 | 0 | 0 |
| CST6 | Q15828 | 0 | 0 | 0 | 0 | 0 |
| CSTB | P04080 | 0 | 602705.8 | 0 | 181463.28 | 0 |
| CSTF1 | Q05048 | 61092.31 | 55976.797 | 0 | 0 | 41862.137 |
| CSTF2 | P33240-2 | 0 | 275702.612 | 0 | 0 | 0 |
| CSTF2T | Q9H0L4 | 0 | 298196.79 | 0 | 0 | 0 |
| CSTF3 | Q12996 | 43923.414 | 45548.637 | 0 | 0 | 0 |

| Gene | ID | s3_32 | s3_33 | s4_41 | s4_42 | s4_43 |
|---|---|---|---|---|---|---|
| CTBP1 | Q13363-2 | 242149.885 | 620678.885 | 235837.42 | 288197.9 | 178748.484 |
| CTBP2 | P56545-2 | 95855.42 | 568377.38 | 0 | 0 | 0 |
| CTCF | P49711 | 0 | 30232.312 | 0 | 0 | 0 |
| CTDNEP1 | O95476 | 0 | 0 | 0 | 0 | 0 |
| CTDP1 | Q9Y5B0-4 | 0 | 0 | 0 | 0 | 0 |
| CTDSP1 | Q9GZU7-2 | 0 | 0 | 0 | 0 | 0 |
| CTDSPL | O15194-2 | 0 | 0 | 0 | 0 | 0 |
| CTDSPL2 | Q05D32-2 | 0 | 0 | 0 | 0 | 0 |
| CTHRC1 | Q96CG8 | 0 | 331764.24 | 0 | 0 | 0 |
| CTIF | O43310-2 | 0 | 0 | 0 | 0 | 0 |
| CTNNA1 | P35221 | 374040.616 | 810247.93 | 260889.81 | 95075.81 | 274688.63 |
| CTNNA1 | P35221-2 | 31562.045 | 0 | 0 | 0 | 0 |
| CTNNA2 | P26232-2 | 462842.68 | 290424.33 | 409573.55 | 139710.86 | 378477.57 |
| CTNNB1 | P35222 | 350762.924 | 446293.386 | 241426.332 | 87808.45 | 205437.03 |
| CTNNBL1 | Q8WYA6-4 | 0 | 0 | 0 | 0 | 0 |
| CTNND1 | O60716-2 | 361491.17 | 611031.76 | 96750.67 | 96150.586 | 103465.67 |
| CTNND1 | O60716-10 | 26371.455 | 0 | 0 | 0 | 0 |
| CTPS1 | P17812 | 121156.71 | 283984.904 | 131444.38 | 0 | 105330.12 |
| CTPS2 | Q9NRF8 | 91297.195 | 0 | 0 | 0 | 0 |
| CTR9 | Q6PD62 | 0 | 0 | 0 | 0 | 0 |
| CTSA | P10619-2 | 0 | 0 | 0 | 0 | 0 |
| CTSB | P07858 | 434337.84 | 493173.62 | 0 | 0 | 0 |
| CTSC | P53634 | 168358.1 | 471964.34 | 0 | 116091.56 | 62471.97 |
| CTSD | P07339 | 901059.2 | 1101760.764 | 643595.94 | 592084.75 | 656150.06 |
| CTSG | P08311 | 0 | 0 | 0 | 0 | 0 |
| CTSH | P09668 | 0 | 0 | 0 | 0 | 0 |
| CTSK | P43235 | 0 | 0 | 0 | 0 | 0 |
| CTSL | P07711 | 0 | 0 | 0 | 0 | 0 |
| CTSS | P25774-2 | 0 | 0 | 0 | 0 | 0 |
| CTSV | O60911 | 0 | 0 | 0 | 0 | 0 |
| CTSZ | Q9UBR2 | 591549.94 | 0 | 490564.97 | 0 | 482446.25 |
| CTTN | Q14247 | 0 | 363972.79 | 0 | 0 | 45849.47 |
| CUL1 | Q13616 | 147418.27 | 0 | 155624.11 | 0 | 156889.34 |
| CUL2 | Q13617-2 | 107598.73 | 0 | 94549.61 | 0 | 138237.9 |
| CUL3 | Q13618-2 | 148331.36 | 0 | 0 | 0 | 131144.47 |
| CUL4A | Q13619 | 0 | 0 | 0 | 0 | 85319.8 |
| CUL4A | Q13619-2 | 0 | 0 | 0 | 0 | 0 |
| CUL4B | Q13620-1 | 0 | 0 | 0 | 0 | 0 |
| CUL5 | Q93034 | 97139.51 | 0 | 134057.95 | 0 | 87472.234 |
| CUL7 | Q14999-2 | 0 | 28590.377 | 28787.082 | 0 | 0 |
| CUSTOS | Q96C57 | 0 | 0 | 0 | 0 | 0 |
| CUTA | O60888-2 | 295933.2 | 505523.84 | 457656.6 | 411113.4 | 303906.2 |
| CUTC | Q9NTM9 | 0 | 0 | 0 | 0 | 0 |

| Gene | ID | s3_32 | s3_33 | s4_41 | s4_42 | s4_43 |
| --- | --- | --- | --- | --- | --- | --- |
| CUX1 | P39880-2 | 0 | 0 | 0 | 0 | 0 |
| CUX1 | Q13948-10 | 0 | 0 | 0 | 0 | 0 |
| CUX2 | O14529 | 0 | 0 | 0 | 0 | 0 |
| CWC15 | Q9P013 | 0 | 0 | 0 | 0 | 0 |
| CWC27 | Q6UX04 | 88744.26 | 0 | 0 | 0 | 0 |
| CWF19L1 | Q69YN2 | 0 | 0 | 0 | 0 | 0 |
| CXorf56 | Q9H5V9-2 | 0 | 0 | 0 | 0 | 0 |
| CXXC1 | Q9P0U4-2 | 0 | 0 | 0 | 0 | 0 |
| CYB5A | P00167 | 0 | 0 | 0 | 0 | 0 |
| CYB5B | O43169 | 246780.45 | 246000.693 | 174954.97 | 0 | 260777.92 |
| CYB5R1 | Q9UHQ9 | 292769.252 | 83127.04 | 277871.256 | 93510.19 | 285900.154 |
| CYB5R2 | Q6BCY4 | 0 | 0 | 274138.53 | 0 | 0 |
| CYB5R2 | Q6BCY4-2 | 0 | 38758.164 | 0 | 0 | 0 |
| CYB5R3 | P00387-2 | 397193.402 | 763205.423 | 633165.93 | 386708.12 | 430892.376 |
| CYBB | P04839 | 0 | 0 | 0 | 0 | 0 |
| CYBC1 | Q9BQA9-2 | 0 | 0 | 0 | 0 | 0 |
| CYC1 | P08574 | 216523.56 | 125447.02 | 210007.074 | 193247.097 | 268281.11 |
| CYCS | P99999 | 0 | 0 | 0 | 0 | 0 |
| CYFIP1 | Q7L576 | 139784.01 | 32388.889 | 140025.833 | 0 | 77111.94 |
| CYGB | Q8WWM9 | 0 | 0 | 0 | 0 | 95683.18 |
| CYP20A1 | Q6UW02-2 | 0 | 25042.531 | 0 | 0 | 0 |
| CYP2G1P | Q6ZSU1 | 0 | 0 | 0 | 0 | 0 |
| CYP51A1 | Q16850-2 | 0 | 0 | 0 | 0 | 0 |
| CYP7B1 | O75881 | 0 | 0 | 0 | 0 | 0 |
| CYRIB | Q9NUQ9 | 95001.88 | 256805.2 | 236716.02 | 174950.11 | 122056.67 |
| CYTH2 | Q99418-2 | 0 | 0 | 0 | 0 | 0 |
| CYTL1 | Q9NRR1 | 0 | 0 | 0 | 0 | 0 |
| CZIB | Q9NWV4 | 128736.03 | 1176723.6 | 166149.36 | 314888.97 | 97386.805 |
| D2HGDH | Q8N465-2 | 0 | 0 | 0 | 0 | 0 |
| DAB2 | P98082 | 119549.03 | 330051.66 | 0 | 0 | 0 |
| DAB2 | P98082-3 | 71236.22 | 52933.023 | 0 | 77292.27 | 95675.76 |
| DACH1 | Q9UI36-2 | 0 | 0 | 0 | 0 | 0 |
| DAD1 | P61803 | 0 | 0 | 0 | 110689.69 | 0 |
| DAG1 | Q14118 | 99041.8 | 0 | 255872.98 | 58102.266 | 150276.38 |
| DAP3 | P51398-2 | 0 | 0 | 0 | 0 | 0 |
| DAPK2 | Q9UIK4-2 | 0 | 0 | 0 | 0 | 0 |
| DARS1 | P14868 | 201860.12 | 684549.73 | 326027.56 | 481830.97 | 178520.22 |
| DARS1 | P14868-2 | 0 | 0 | 0 | 0 | 0 |
| DARS2 | Q6PI48 | 0 | 0 | 0 | 0 | 0 |
| DAXX | Q9UER7-2 | 0 | 0 | 0 | 0 | 0 |
| DAXX | Q9UER7 | 0 | 0 | 0 | 0 | 0 |
| DAZAP1 | Q96EP5-2 | 198900.006 | 408758.5 | 282910.05 | 48971.35 | 153330.4 |
| DBI | P07108-2 | 0 | 0 | 0 | 0 | 0 |

| Gene | ID | s3_32 | s3_33 | s4_41 | s4_42 | s4_43 |
|---|---|---|---|---|---|---|
| DBN1 | Q16643 | 1682506.2 | 3575008.8 | 1659594.8 | 1498210.8 | 1646195.2 |
| DBN1 | Q16643-3 | 96755.734 | 82943.9 | 98064.64 | 69792.19 | 99965.19 |
| DBNL | Q9UJU6-2 | 149663.7 | 492802.25 | 164224.66 | 280098.16 | 0 |
| DBNL | Q9UJU6 | 0 | 0 | 0 | 0 | 0 |
| DBR1 | Q9UK59 | 0 | 0 | 0 | 0 | 0 |
| DBT | P11182 | 102273.67 | 0 | 0 | 0 | 108625.484 |
| DCAF11 | Q8TEB1 | 0 | 0 | 0 | 0 | 0 |
| DCAF6 | Q58WW2-2 | 0 | 0 | 0 | 0 | 0 |
| DCAF7 | P61962 | 0 | 182901.58 | 78565.62 | 0 | 0 |
| DCAF8 | Q5TAQ9 | 0 | 0 | 0 | 0 | 0 |
| DCAKD | Q8WVC6 | 0 | 0 | 0 | 0 | 0 |
| DCAKD | Q8WVC6-2 | 0 | 0 | 0 | 0 | 0 |
| DCD | P81605 | 0 | 0 | 0 | 0 | 0 |
| DCDC2B | A2VCK2 | 0 | 0 | 0 | 0 | 0 |
| DCHS1 | Q96JQ0 | 399803.53 | 30000.22 | 463365.75 | 0 | 453488.34 |
| DCK | P27707 | 0 | 0 | 0 | 0 | 0 |
| DCLK1 | O15075-2 | 233924.53 | 42222.4 | 337885.364 | 88119.805 | 380373.5 |
| DCN | P07585 | 1267464.605 | 697592.257 | 1867456.62 | 1791798.334 | 1766287.3 |
| DCP1A | Q9NPI6-2 | 0 | 0 | 0 | 0 | 0 |
| DCP1A | Q9NPI6 | 40688.52 | 35025.406 | 0 | 0 | 43124.76 |
| DCP1B | Q8IZD4 | 0 | 0 | 0 | 0 | 0 |
| DCPS | Q96C86 | 379861.1 | 0 | 513398.84 | 370756.44 | 486400.25 |
| DCTD | P32321-2 | 0 | 0 | 0 | 0 | 0 |
| DCTN1 | Q14203-3 | 248415.78 | 357550.703 | 260951.36 | 266685.47 | 233836.61 |
| DCTN2 | Q13561 | 497474.1 | 890207.3 | 545178.1 | 843749.2 | 353850.53 |
| DCTN2 | Q13561-2 | 65082.848 | 92432.53 | 79530.05 | 81981.88 | 0 |
| DCTN3 | O75935-3 | 0 | 0 | 0 | 0 | 0 |
| DCTN4 | Q9UJW0-3 | 200987.06 | 0 | 181926 | 0 | 193323.5 |
| DCTN4 | Q9UJW0-2 | 0 | 0 | 0 | 0 | 0 |
| DCTN5 | Q9BTE1-2 | 0 | 0 | 0 | 0 | 0 |
| DCTN6 | O00399 | 92439.59 | 0 | 0 | 0 | 98031.79 |
| DCTPP1 | Q9H773 | 0 | 0 | 0 | 0 | 0 |
| DCUN1D1 | Q96GG9 | 177240.48 | 0 | 225058.78 | 0 | 248554.38 |
| DCX | O43602-2 | 176718.11 | 242634.343 | 0 | 0 | 138369.69 |
| DCXR | Q7Z4W1 | 0 | 0 | 0 | 0 | 0 |
| DDAH1 | O94760 | 275370.25 | 388653.47 | 268929.44 | 401127.34 | 624505.75 |
| DDAH2 | O95865 | 1470734.5 | 3374917.36 | 2104645 | 1939033.1 | 1858130.5 |
| DDB1 | Q16531 | 206678.92 | 365537.002 | 241009.25 | 236684.57 | 185899.71 |
| DDI2 | Q5TDH0-3 | 0 | 0 | 0 | 0 | 0 |
| DDO | Q99489-3 | 0 | 0 | 0 | 0 | 0 |
| DDOST | P39656 | 414619.3 | 644262.52 | 401859.32 | 177564.37 | 361816.89 |
| DDRGK1 | Q96HY6 | 155266.54 | 81640.324 | 238636.59 | 49950.586 | 203362.95 |
| DDT | P30046 | 282951.47 | 0 | 0 | 0 | 198939.83 |

| Gene | ID | s3_32 | s3_33 | s4_41 | s4_42 | s4_43 |
|---|---|---|---|---|---|---|
| DDX1 | Q92499 | 627217.8 | 636982.703 | 778524.014 | 599466.86 | 545797.6 |
| DDX10 | Q13206 | 0 | 0 | 0 | 0 | 0 |
| DDX17 | Q92841 | 386143.46 | 1290477.86 | 391425.97 | 433475.184 | 554406.675 |
| DDX18 | Q9NVP1 | 130996.91 | 0 | 0 | 0 | 0 |
| DDX19A | Q9NUU7 | 100731.086 | 561928.8 | 368052.2 | 386271.97 | 164840.6 |
| DDX19B | Q9UMR2 | 89920.64 | 0 | 357340.22 | 378045.53 | 161830.19 |
| DDX20 | Q9UHI6 | 0 | 0 | 0 | 0 | 0 |
| DDX21 | Q9NR30-2 | 0 | 243512.565 | 0 | 0 | 0 |
| DDX23 | Q9BUQ8 | 0 | 0 | 0 | 0 | 0 |
| DDX24 | Q9GZR7-2 | 0 | 0 | 0 | 0 | 0 |
| DDX27 | Q96GQ7 | 0 | 0 | 0 | 0 | 0 |
| DDX31 | Q9H8H2 | 0 | 0 | 0 | 0 | 0 |
| DDX31 | Q9H8H2-2 | 0 | 0 | 0 | 0 | 0 |
| DDX39A | O00148 | 540833.4 | 911310.94 | 757063.2 | 391569.12 | 604872.8 |
| DDX39B | Q13838-2 | 822855.8 | 1140259.168 | 938584.85 | 505726.78 | 821275.06 |
| DDX3X | O00571 | 412449.514 | 919236.69 | 343502.1 | 440330.34 | 258150.645 |
| DDX3Y | O15523 | 351914.6 | 707695.16 | 331791.29 | 397193.144 | 257485.68 |
| DDX41 | Q9UJV9 | 0 | 0 | 0 | 0 | 0 |
| DDX42 | Q86XP3 | 187660.36 | 286067.97 | 209778.03 | 276203.8 | 176901.34 |
| DDX42 | Q86XP3-2 | 0 | 0 | 0 | 0 | 0 |
| DDX46 | Q7L014 | 73973.17 | 305131.94 | 0 | 0 | 82853.086 |
| DDX47 | Q9H0S4-2 | 0 | 0 | 0 | 0 | 0 |
| DDX5 | P17844 | 268265.36 | 1082430.983 | 50525.164 | 70542.25 | 249234.87 |
| DDX50 | Q9BQ39 | 86377.555 | 232626.45 | 0 | 0 | 0 |
| DDX52 | Q9Y2R4 | 0 | 0 | 0 | 0 | 0 |
| DDX54 | Q8TDD1-2 | 0 | 0 | 0 | 0 | 0 |
| DDX56 | Q9NY93-2 | 0 | 0 | 0 | 0 | 0 |
| DDX6 | P26196 | 144810.55 | 425015.214 | 177256.706 | 28998.115 | 230838.354 |
| DECR1 | Q16698-2 | 309518.25 | 729009.06 | 311417.06 | 407823.16 | 283267.62 |
| DEFA1 | P59665 | 0 | 0 | 0 | 0 | 0 |
| DEFA4 | P12838 | 0 | 0 | 0 | 0 | 0 |
| DEGS1 | O15121 | 0 | 30487.191 | 0 | 0 | 0 |
| DEK | P35659 | 0 | 273503.25 | 0 | 0 | 0 |
| DENND10 | Q8TCE6 | 0 | 0 | 0 | 0 | 0 |
| DENND2A | Q9ULE3-2 | 0 | 0 | 0 | 0 | 0 |
| DENND4C | Q5VZ89-3 | 0 | 0 | 0 | 0 | 0 |
| DENR | O43583 | 254110.88 | 372258.47 | 0 | 0 | 279754.7 |
| DEPDC5 | O75140-1 | 0 | 0 | 0 | 0 | 0 |
| DEPTOR | Q8TB45 | 0 | 0 | 0 | 0 | 0 |
| DERA | Q9Y315 | 0 | 0 | 0 | 0 | 0 |
| DERL1 | Q9BUN8-2 | 0 | 0 | 0 | 0 | 0 |
| DERL2 | Q9GZP9 | 0 | 277850.94 | 0 | 0 | 0 |
| DES | P17661 | 4627566.384 | 2884321.93 | 5022698.4 | 4190527.99 | 4604501.56 |

| Gene | ID | s3_32 | s3_33 | s4_41 | s4_42 | s4_43 |
| --- | --- | --- | --- | --- | --- | --- |
| DESI2 | Q9BSY9 | 0 | 0 | 0 | 0 | 0 |
| DFFA | O00273 | 100982.164 | 0 | 0 | 0 | 69088.97 |
| DFFB | O76075-2 | 0 | 0 | 0 | 0 | 0 |
| DGAT1 | O75907 | 0 | 0 | 0 | 0 | 0 |
| DGKA | P23743 | 0 | 0 | 0 | 0 | 0 |
| DGLUCY | Q7Z3D6-2 | 0 | 0 | 0 | 0 | 0 |
| DGUOK | Q16854-2 | 0 | 0 | 0 | 0 | 0 |
| DHCR24 | Q15392-2 | 0 | 0 | 0 | 0 | 0 |
| DHCR7 | Q9UBM7 | 0 | 0 | 0 | 0 | 0 |
| DHFR | P00374-2 | 0 | 0 | 0 | 0 | 0 |
| DHPS | P49366-2 | 0 | 0 | 0 | 0 | 0 |
| DHRS1 | Q96LJ7 | 0 | 0 | 0 | 0 | 0 |
| DHRS11 | Q6UWP2 | 0 | 0 | 0 | 0 | 0 |
| DHRS4L2 | Q6PKH6-2 | 0 | 0 | 0 | 0 | 0 |
| DHRS7 | Q9Y394-2 | 240584.445 | 34106.32 | 335728.845 | 230241.3 | 369442.2 |
| DHRS7B | Q6IAN0 | 0 | 0 | 0 | 0 | 0 |
| DHRS7C | A6NNS2-2 | 39198.652 | 0 | 100596.792 | 98183.41 | 43312.79 |
| DHTKD1 | Q96HY7 | 0 | 0 | 0 | 0 | 0 |
| DHX15 | O43143 | 569481.37 | 851446.336 | 500878.36 | 376278.364 | 461102.033 |
| DHX16 | O60231 | 0 | 0 | 0 | 0 | 0 |
| DHX29 | Q7Z478 | 0 | 0 | 0 | 0 | 0 |
| DHX30 | Q7L2E3-2 | 0 | 0 | 0 | 0 | 0 |
| DHX36 | Q9H2U1-3 | 0 | 0 | 0 | 0 | 0 |
| DHX38 | Q92620 | 0 | 0 | 0 | 0 | 0 |
| DHX40 | Q8IX18-2 | 0 | 0 | 0 | 0 | 0 |
| DHX57 | Q6P158 | 0 | 0 | 0 | 0 | 0 |
| DHX8 | Q14562 | 0 | 0 | 0 | 0 | 0 |
| DHX9 | Q08211 | 713487.424 | 1129212.285 | 807907.96 | 468472.01 | 503460.21 |
| DIABLO | Q9NR28-2 | 0 | 0 | 0 | 0 | 0 |
| DIAPH1 | O60610-2 | 0 | 0 | 0 | 0 | 0 |
| DIAPH3 | Q9NSV4-2 | 0 | 0 | 0 | 0 | 0 |
| DICER1 | Q9UPY3 | 0 | 0 | 0 | 0 | 0 |
| DIDO1 | Q9BTC0 | 0 | 0 | 0 | 0 | 0 |
| DIMT1 | Q9UNQ2 | 0 | 0 | 0 | 0 | 0 |
| DIP2A | Q14689-5 | 0 | 0 | 0 | 0 | 0 |
| DIP2B | Q9P265 | 0 | 0 | 0 | 0 | 0 |
| DIP2C | Q9Y2E4 | 0 | 0 | 0 | 0 | 0 |
| DIS3 | Q9Y2L1 | 0 | 0 | 0 | 0 | 0 |
| DIS3 | Q9Y2L1-2 | 0 | 0 | 0 | 0 | 0 |
| DIS3L2 | Q8IYB7-2 | 0 | 0 | 0 | 0 | 0 |
| DKC1 | O60832 | 117398.41 | 108369.555 | 0 | 0 | 86742.78 |
| DKC1 | O60832-2 | 0 | 0 | 0 | 0 | 0 |
| DLAT | P10515 | 454938.145 | 419342.61 | 468198.38 | 428926.525 | 437044.1 |

| Gene | ID | s3_32 | s3_33 | s4_41 | s4_42 | s4_43 |
| --- | --- | --- | --- | --- | --- | --- |
| DLD | P09622 | 806010.25 | 853198.6 | 1104918.9 | 928252.7 | 867646.2 |
| DLD | P09622-3 | 0 | 34594.504 | 66239.76 | 0 | 0 |
| DLD | P09622-2 | 0 | 0 | 0 | 0 | 0 |
| DLG1 | Q12959-2 | 112876.484 | 0 | 0 | 0 | 104560.375 |
| DLG1 | Q12959-3 | 112876.484 | 0 | 0 | 0 | 104560.375 |
| DLG3 | Q92796-2 | 0 | 0 | 0 | 0 | 0 |
| DLGAP4 | Q9Y2H0-1 | 0 | 0 | 0 | 0 | 0 |
| DLST | P36957 | 398809.62 | 0 | 495004.732 | 701860.06 | 138485.89 |
| DLST | P36957-2 | 0 | 0 | 0 | 0 | 0 |
| DMAC1 | Q96GE9-2 | 0 | 0 | 0 | 0 | 0 |
| DMAC2L | Q99766 | 0 | 0 | 0 | 0 | 0 |
| DMAP1 | Q9NPF5 | 0 | 0 | 0 | 0 | 0 |
| DMD | P11532-11 | 129284.91 | 20394.166 | 267268.732 | 55238.176 | 153312.837 |
| DMD | P11532 | 50269.61 | 48242.387 | 83063.445 | 115000.1 | 96847.39 |
| DMKN | Q6E0U4-16 | 0 | 0 | 0 | 0 | 0 |
| DMPK | Q09013-11 | 0 | 0 | 0 | 0 | 0 |
| DMTN | Q08495-2 | 0 | 0 | 0 | 0 | 0 |
| DNAAF5 | Q86Y56 | 0 | 0 | 0 | 0 | 0 |
| DNAJA1 | P31689 | 199621.16 | 48118.062 | 237340.52 | 62851.33 | 220645.2 |
| DNAJA2 | O60884 | 422562.56 | 501359.94 | 731374.938 | 280059.514 | 534135.46 |
| DNAJA3 | Q96EY1 | 0 | 30206.482 | 0 | 0 | 0 |
| DNAJA3 | Q96EY1-2 | 0 | 30207.672 | 0 | 0 | 0 |
| DNAJA4 | Q8WW22-2 | 0 | 0 | 203116.72 | 50805.77 | 86150.87 |
| DNAJB1 | P25685 | 0 | 0 | 0 | 0 | 0 |
| DNAJB1 | P25685-2 | 0 | 0 | 0 | 0 | 0 |
| DNAJB11 | Q9UBS4 | 0 | 349950.743 | 0 | 0 | 0 |
| DNAJB2 | P25686-2 | 0 | 0 | 0 | 0 | 52825.043 |
| DNAJB4 | Q9UDY4 | 0 | 0 | 323294.1 | 354738.28 | 279195.94 |
| DNAJB5 | O75953-4 | 0 | 0 | 0 | 0 | 0 |
| DNAJB6 | O75190-3 | 83136.16 | 0 | 0 | 0 | 96762.81 |
| DNAJB6 | O75190 | 0 | 46891.098 | 66030.97 | 61820.977 | 71621.81 |
| DNAJC10 | Q8IXB1 | 162403.47 | 62551.01 | 64325.016 | 0 | 113078.664 |
| DNAJC10 | Q8IXB1-2 | 0 | 0 | 0 | 0 | 0 |
| DNAJC11 | Q9NVH1-3 | 61085.69 | 56482.723 | 52337.918 | 59706.44 | 66978.37 |
| DNAJC11 | Q9NVH1-2 | 0 | 0 | 0 | 0 | 0 |
| DNAJC13 | O75165 | 155150.914 | 38301.332 | 28581.76 | 0 | 80959.08 |
| DNAJC14 | Q6Y2X3 | 0 | 0 | 0 | 0 | 0 |
| DNAJC16 | Q9Y2G8 | 0 | 0 | 0 | 0 | 0 |
| DNAJC17 | Q9NVM6 | 93542.234 | 0 | 91174.914 | 0 | 0 |
| DNAJC19 | Q96DA6 | 0 | 0 | 0 | 0 | 0 |
| DNAJC2 | Q99543 | 0 | 0 | 0 | 0 | 0 |
| DNAJC3 | Q13217 | 124399.445 | 0 | 115681.43 | 0 | 130784.77 |
| DNAJC5 | Q9H3Z4 | 90601.61 | 0 | 0 | 0 | 68197.195 |

| Gene | ID | s3_32 | s3_33 | s4_41 | s4_42 | s4_43 |
| --- | --- | --- | --- | --- | --- | --- |
| DNAJC7 | Q99615 | 129115.99 | 0 | 140929.28 | 0 | 151748.47 |
| DNAJC8 | O75937 | 224889.77 | 0 | 229304.64 | 190341.61 | 198755.16 |
| DNAJC9 | Q8WXX5 | 207204.98 | 0 | 148051.52 | 172699.17 | 149575.64 |
| DNASE1L1 | P49184 | 0 | 0 | 0 | 0 | 0 |
| DNM1 | Q05193-3 | 116131.016 | 0 | 0 | 0 | 154206.22 |
| DNM1L | O00429-6 | 268221.3 | 128905.7 | 274461.9 | 133178.1 | 240361.5 |
| DNM1L | O00429-2 | 0 | 28938.68 | 0 | 0 | 0 |
| DNM2 | P50570-2 | 201450.94 | 223207.023 | 330672.27 | 82574.914 | 270994.564 |
| DNM2 | P50570-3 | 197688.88 | 169380.42 | 259007.89 | 0 | 203076.69 |
| DNMBP | Q6XZF7 | 0 | 0 | 0 | 0 | 0 |
| DNMT1 | P26358-2 | 0 | 0 | 0 | 0 | 0 |
| DNMT3A | Q9Y6K1 | 0 | 0 | 0 | 0 | 0 |
| DNPEP | Q9ULA0 | 0 | 101804.77 | 0 | 0 | 0 |
| DNPH1 | O43598 | 48418.55 | 0 | 0 | 0 | 103785.266 |
| DNTTIP1 | Q9H147 | 0 | 58967.055 | 0 | 0 | 0 |
| DNTTIP2 | Q5QJE6 | 0 | 0 | 0 | 0 | 0 |
| DOCK1 | Q14185 | 91697.39 | 0 | 0 | 0 | 0 |
| DOCK7 | Q96N67-3 | 0 | 0 | 0 | 0 | 0 |
| DOCK7 | Q96N67-2 | 31918.072 | 31254.162 | 0 | 0 | 0 |
| DOCK9 | Q9BZ29-3 | 0 | 0 | 0 | 0 | 0 |
| DOLPP1 | Q86YN1 | 0 | 0 | 0 | 0 | 0 |
| DPAGT1 | Q9H3H5-2 | 0 | 0 | 0 | 0 | 0 |
| DPF2 | Q92785 | 0 | 62997.215 | 116850.87 | 0 | 0 |
| DPH5 | Q9H2P9-2 | 0 | 0 | 0 | 0 | 0 |
| DPH6 | Q7L8W6 | 0 | 0 | 0 | 0 | 0 |
| DPM1 | O60762 | 0 | 41273.637 | 0 | 0 | 0 |
| DPP3 | Q9NY33 | 149372.14 | 213385.33 | 239482.31 | 174633.97 | 79372.195 |
| DPP4 | P27487 | 0 | 0 | 0 | 0 | 0 |
| DPP7 | Q9UHL4 | 0 | 0 | 0 | 0 | 0 |
| DPP9 | Q86TI2-2 | 0 | 0 | 0 | 0 | 0 |
| DPT | Q07507 | 157661.53 | 123975.84 | 289345.815 | 281003.153 | 306530.774 |
| DPY19L1 | Q2PZI1 | 269173.932 | 51066.387 | 0 | 0 | 0 |
| DPY19L3 | Q6ZPD9 | 0 | 0 | 0 | 0 | 0 |
| DPY19L4 | Q7Z388 | 0 | 0 | 0 | 0 | 0 |
| DPY30 | Q9C005 | 0 | 0 | 61725.695 | 23379.156 | 38499.484 |
| DPYD | Q12882 | 0 | 0 | 0 | 0 | 0 |
| DPYS | Q14117 | 0 | 0 | 0 | 0 | 0 |
| DPYSL2 | Q16555 | 1473221.11 | 1928967.52 | 1208500.84 | 1309078.67 | 1507833.23 |
| DPYSL3 | Q14195-2 | 879300.988 | 1524142.45 | 783397.58 | 1228591.47 | 1007097.334 |
| DPYSL4 | O14531 | 0 | 0 | 0 | 0 | 28017.975 |
| DPYSL5 | Q9BPU6 | 206249.77 | 277265.8 | 231923.47 | 181449.03 | 189124.53 |
| DR1 | Q01658 | 0 | 325303.72 | 0 | 0 | 0 |
| DRAP1 | Q14919-2 | 88753.1 | 0 | 0 | 0 | 91456.11 |

| Gene | ID | s3_32 | s3_33 | s4_41 | s4_42 | s4_43 |
|---|---|---|---|---|---|---|
| DRG1 | Q9Y295 | 111717.34 | 105012.04 | 176561.22 | 0 | 124426.266 |
| DRG2 | P55039 | 0 | 0 | 0 | 0 | 0 |
| DSC1 | Q08554-2 | 0 | 0 | 0 | 0 | 0 |
| DSC2 | Q02487-2 | 39203.79 | 0 | 0 | 0 | 0 |
| DSC3 | Q14574-2 | 90304.84 | 0 | 0 | 0 | 0 |
| DSG1 | Q02413 | 0 | 0 | 0 | 0 | 0 |
| DSG2 | Q14126 | 31180.18 | 14550.061 | 0 | 0 | 0 |
| DSG3 | P32926 | 41092.613 | 0 | 0 | 0 | 0 |
| DSP | P15924 | 334195.467 | 110370.27 | 110259.53 | 146331.5 | 94101.22 |
| DSPP | Q9NZW4 | 0 | 0 | 0 | 0 | 0 |
| DST | Q03001 | 44037.016 | 37959.54 | 0 | 0 | 0 |
| DSTN | P60981 | 543333 | 292226.88 | 1072230.04 | 713288.56 | 1063886.02 |
| DSTN | P60981-2 | 0 | 0 | 0 | 0 | 0 |
| DTD1 | Q8TEA8 | 0 | 0 | 0 | 0 | 240602.38 |
| DTD2 | Q96FN9 | 0 | 0 | 0 | 0 | 0 |
| DTNA | Q9Y4J8-12 | 0 | 0 | 98566.36 | 0 | 97223.92 |
| DTNA | Q9Y4J8-13 | 0 | 0 | 0 | 0 | 0 |
| DTNA | Q9Y4J8 | 0 | 0 | 26812.053 | 70096.97 | 0 |
| DTYMK | P23919-2 | 0 | 0 | 0 | 0 | 0 |
| DUPD1 | Q68J44 | 0 | 0 | 0 | 0 | 0 |
| DUS2 | Q9NX74 | 0 | 0 | 0 | 0 | 0 |
| DUSP12 | Q9UNI6 | 0 | 0 | 80619.766 | 0 | 0 |
| DUSP23 | Q9BVJ7 | 0 | 0 | 0 | 0 | 0 |
| DUSP27 | Q5VZP5 | 0 | 0 | 0 | 0 | 0 |
| DUSP28 | Q4G0W2 | 0 | 0 | 0 | 0 | 0 |
| DUSP3 | P51452 | 0 | 0 | 247800.39 | 455705.25 | 173625.94 |
| DUSP8 | Q13202 | 0 | 0 | 0 | 0 | 0 |
| DUT | P33316 | 424784.38 | 865476.7 | 280088.4 | 350924.97 | 175414.95 |
| DUT | P33316-2 | 0 | 0 | 0 | 0 | 0 |
| DVL2 | O14641 | 0 | 0 | 0 | 0 | 0 |
| DYNC1H1 | Q14204 | 511618.598 | 410780.26 | 631536.336 | 368987.045 | 603269.028 |
| DYNC1I1 | O14576-2 | 0 | 0 | 0 | 0 | 0 |
| DYNC1I2 | Q13409-2 | 374212.66 | 288981.44 | 475549.387 | 453183.72 | 438250.6 |
| DYNC1I2 | Q13409 | 0 | 0 | 0 | 0 | 0 |
| DYNC1LI1 | Q9Y6G9 | 68242.99 | 0 | 0 | 0 | 66494.836 |
| DYNC1LI2 | O43237 | 190605.45 | 366679.06 | 216022.67 | 341777.94 | 217493.84 |
| DYNC2H1 | Q8NCM8-2 | 0 | 0 | 0 | 0 | 0 |
| DYNLL1 | P63167 | 89903.55 | 486736.97 | 0 | 0 | 0 |
| DYNLL2 | Q96FJ2 | 0 | 0 | 0 | 0 | 0 |
| DYNLRB1 | Q9NP97 | 185424.3 | 0 | 392047.58 | 0 | 246867.6 |
| DYNLT1 | P63172 | 0 | 0 | 0 | 0 | 0 |
| DYSF | O75923-2 | 254370.797 | 41340.344 | 570252.795 | 456647.155 | 443601.91 |
| EARS2 | Q5JPH6-2 | 0 | 0 | 0 | 0 | 0 |

| Gene | ID | s3_32 | s3_33 | s4_41 | s4_42 | s4_43 |
| --- | --- | --- | --- | --- | --- | --- |
| EBF1 | Q9UH73 | 61151.008 | 78742.51 | 51083.664 | 0 | 63712.63 |
| EBF2 | Q9HAK2 | 51790.15 | 85314.55 | 50824.38 | 0 | 63807.832 |
| EBF3 | Q9H4W6-2 | 0 | 0 | 0 | 0 | 0 |
| EBF3 | Q9H4W6 | 74457.516 | 105377.02 | 42684.582 | 0 | 0 |
| EBNA1BP2 | Q99848 | 0 | 0 | 0 | 0 | 0 |
| EBP | Q15125 | 0 | 0 | 0 | 0 | 0 |
| ECE1 | P42892 | 0 | 0 | 0 | 0 | 0 |
| ECH1 | Q13011 | 699088.25 | 1366134.1 | 1020375.6 | 1211868.4 | 764910.3 |
| ECHDC1 | Q9NTX5-2 | 0 | 0 | 0 | 0 | 0 |
| ECHDC2 | Q86YB7 | 0 | 0 | 0 | 0 | 0 |
| ECHDC3 | Q96DC8 | 0 | 0 | 0 | 0 | 0 |
| ECHS1 | P30084 | 489539.1 | 1140791.916 | 638148.1 | 913986.25 | 526002.2 |
| ECI1 | P42126 | 257539.92 | 394593.72 | 337750.25 | 385051.2 | 315846.34 |
| ECI1 | P42126-2 | 0 | 0 | 0 | 0 | 0 |
| ECI2 | O75521-2 | 92673.2 | 124838.17 | 0 | 0 | 76921.484 |
| ECM1 | Q16610-4 | 0 | 31375.615 | 0 | 0 | 0 |
| ECM2 | O94769 | 0 | 0 | 0 | 0 | 58824.906 |
| ECPAS | Q5VYK3 | 118912.055 | 0 | 196570.97 | 166891.34 | 131521.66 |
| ECSIT | Q9BQ95 | 0 | 0 | 0 | 0 | 0 |
| EDC3 | Q96F86 | 0 | 46691.812 | 0 | 0 | 0 |
| EDC4 | Q6P2E9 | 86367.31 | 94370.184 | 80996.61 | 73279.61 | 91157.99 |
| EDF1 | O60869-2 | 0 | 0 | 0 | 0 | 0 |
| EDIL3 | O43854-2 | 0 | 34583.19 | 0 | 0 | 0 |
| EEA1 | Q15075 | 298855.44 | 372235.53 | 403417.47 | 577694.9 | 305419.22 |
| EEF1A1 | P68104 | 5011338 | 5951429.68 | 4717310.77 | 4780378.62 | 5629516.584 |
| EEF1A1P5 | Q5VTE0 | 4676603.5 | 5501036 | 4151702 | 4229856 | 4934303 |
| EEF1A2 | Q05639 | 2896001 | 7081201.31 | 5638002.19 | 6084689.51 | 4549917 |
| EEF1AKMT2 | Q5JPI9 | 0 | 0 | 0 | 0 | 0 |
| EEF1AKNMT | Q8N6R0-3 | 0 | 0 | 0 | 0 | 0 |
| EEF1B2 | P24534 | 600517.44 | 1522043.1 | 539630.6 | 1194519.4 | 325743.7 |
| EEF1D | P29692 | 149611.56 | 944059.06 | 47686.875 | 256681.19 | 156192.03 |
| EEF1D | P29692-3 | 149563.33 | 867561.06 | 47563.027 | 257513.38 | 156141.69 |
| EEF1D | P29692-2 | 0 | 0 | 0 | 0 | 0 |
| EEF1E1 | O43324 | 188832.62 | 56821.78 | 154847.1 | 0 | 164233.23 |
| EEF1G | P26641 | 534139.5 | 983455.46 | 768726.08 | 0 | 442662.94 |
| EEF2 | P13639 | 1925326.864 | 2174595.996 | 1831687.69 | 1331392.13 | 1818458.93 |
| EEFSEC | P57772 | 29366.771 | 103972.9 | 76474.164 | 0 | 52605.617 |
| EFEMP1 | Q12805-2 | 100920.05 | 74989.264 | 47171.574 | 0 | 56245.945 |
| EFEMP2 | O95967 | 84285.05 | 106611.805 | 76978.18 | 66104.055 | 160048.796 |
| EFHD1 | Q9BUP0 | 0 | 0 | 187369.774 | 56779.85 | 0 |
| EFHD2 | Q96C19 | 0 | 0 | 0 | 0 | 0 |
| EFL1 | Q7Z2Z2 | 81192.555 | 0 | 0 | 0 | 93633.57 |
| EFNB1 | P98172 | 0 | 0 | 0 | 0 | 0 |

| Gene | ID | s3_32 | s3_33 | s4_41 | s4_42 | s4_43 |
|---|---|---|---|---|---|---|
| EFR3A | Q14156-2 | 0 | 0 | 0 | 0 | 0 |
| EFTUD2 | Q15029 | 609055.4 | 716220.6 | 513254.7 | 0 | 456577.75 |
| EFTUD2 | Q15029-2 | 35033.836 | 115194.59 | 80476.89 | 62950.33 | 79359.836 |
| EGFL7 | Q9UHF1 | 0 | 0 | 0 | 0 | 0 |
| EGFLAM | Q63HQ2-2 | 0 | 0 | 0 | 0 | 0 |
| EGFR | P00533 | 59116.13 | 0 | 0 | 0 | 0 |
| EGFR | P00533-3 | 0 | 19444.676 | 0 | 0 | 0 |
| EGLN1 | Q9GZT9-2 | 0 | 0 | 0 | 0 | 0 |
| EHBP1 | Q8NDI1-2 | 0 | 0 | 0 | 0 | 0 |
| EHBP1L1 | Q8N3D4 | 106581.45 | 0 | 258090.5 | 462519.91 | 264897.63 |
| EHD1 | Q9H4M9 | 618644.6 | 321145.22 | 879145.42 | 966310.58 | 754756.58 |
| EHD2 | Q9NZN4 | 213169.36 | 0 | 272536.9 | 361030.25 | 237652.58 |
| EHD2 | Q9NZN4-2 | 0 | 0 | 0 | 0 | 0 |
| EHD4 | Q9H223 | 149921.52 | 0 | 216305.7 | 276392.7 | 194776.83 |
| EHMT1 | Q9H9B1 | 0 | 38687.137 | 0 | 0 | 0 |
| EHMT2 | Q96KQ7 | 0 | 0 | 0 | 0 | 0 |
| EHMT2 | Q96KQ7-2 | 0 | 76605.4 | 0 | 0 | 0 |
| EI24 | O14681 | 0 | 0 | 0 | 0 | 0 |
| EIF1 | P41567 | 155078.62 | 282182.38 | 0 | 295710.56 | 518689.88 |
| EIF1AX | P47813 | 183962.64 | 0 | 0 | 0 | 171902 |
| EIF1B | O60739 | 0 | 271729.75 | 0 | 0 | 0 |
| EIF2A | Q9BY44-3 | 0 | 0 | 0 | 0 | 0 |
| EIF2AK2 | P19525 | 166509.64 | 269349.75 | 158973.75 | 179061.98 | 125997.03 |
| EIF2AK4 | Q9P2K8-2 | 0 | 0 | 0 | 0 | 0 |
| EIF2B1 | Q14232 | 143138.08 | 285169.88 | 0 | 0 | 123031.4 |
| EIF2B2 | P49770 | 0 | 0 | 0 | 0 | 1296440 |
| EIF2B3 | Q9NR50-2 | 0 | 0 | 0 | 0 | 0 |
| EIF2B4 | Q9UI10 | 0 | 0 | 0 | 0 | 0 |
| EIF2B5 | Q13144 | 0 | 0 | 0 | 0 | 0 |
| EIF2D | P41214-2 | 216654.39 | 0 | 0 | 0 | 196601.64 |
| EIF2S1 | P05198 | 436914.38 | 545097.3 | 503248 | 366112.66 | 407203.12 |
| EIF2S2 | P20042 | 147296.75 | 370442.03 | 177333.3 | 162007.84 | 176413.17 |
| EIF2S3 | P41091 | 408266.2 | 477035.22 | 427833.1 | 298658.34 | 365966.97 |
| EIF3A | Q14152 | 444930.6 | 488115.199 | 341320.5 | 0 | 277043.53 |
| EIF3B | P55884-2 | 288551.03 | 615042.93 | 305649.62 | 431175.56 | 234373.17 |
| EIF3CL | B5ME19 | 241130.14 | 0 | 230303.8 | 0 | 174241.53 |
| EIF3D | O15371-3 | 269056.28 | 332925.182 | 292855.818 | 314939.433 | 298257.836 |
| EIF3D | O15371-2 | 0 | 0 | 0 | 0 | 0 |
| EIF3E | P60228 | 178577.537 | 0 | 180259.146 | 0 | 182319.64 |
| EIF3F | O00303 | 161516.55 | 442721.193 | 162212.2 | 0 | 109216.11 |
| EIF3G | O75821 | 175087.25 | 299587.9 | 242258.64 | 0 | 100907.9 |
| EIF3H | O15372 | 482663.84 | 481280.645 | 448093.7 | 417810.97 | 364718.75 |
| EIF3I | Q13347 | 360499.28 | 424017.47 | 480840.78 | 539629.44 | 364932.28 |

| Gene | ID | s3_32 | s3_33 | s4_41 | s4_42 | s4_43 |
|---|---|---:|---:|---:|---:|---:|
| EIF3J | O75822-3 | 84110.32 | 308498.44 | 87419.37 | 158911.31 | 74798.38 |
| EIF3K | Q9UBQ5 | 268807.78 | 417345.9 | 238223.11 | 0 | 230366.69 |
| EIF3K | Q9UBQ5-2 | 0 | 0 | 0 | 0 | 0 |
| EIF3L | Q9Y262-2 | 140010.2 | 372492.716 | 150408.2 | 0 | 115565.39 |
| EIF3M | Q7L2H7 | 459423.97 | 355347.5 | 416621.84 | 226064.1 | 308211.34 |
| EIF4A1 | P60842 | 2007357.2 | 1126151.09 | 1423608.4 | 622801.8 | 1936785.34 |
| EIF4A2 | Q14240-2 | 1634582.2 | 886368.776 | 1193478.4 | 402819.1 | 1336087.2 |
| EIF4A3 | P38919 | 428957.38 | 451305.78 | 452561.44 | 341162.16 | 615578.04 |
| EIF4B | P23588-2 | 94922.17 | 0 | 97669.73 | 121925.34 | 73330.82 |
| EIF4B | P23588 | 0 | 0 | 0 | 0 | 0 |
| EIF4E | P06730-2 | 0 | 0 | 0 | 0 | 0 |
| EIF4E2 | O60573-2 | 0 | 50442.668 | 0 | 0 | 0 |
| EIF4ENIF1 | Q9NRA8-3 | 0 | 0 | 0 | 0 | 0 |
| EIF4ENIF1 | Q9NRA8-2 | 0 | 0 | 0 | 0 | 0 |
| EIF4G1 | Q04637-3 | 165451.435 | 439743.203 | 129372.68 | 88034.31 | 134714.75 |
| EIF4G1 | Q04637 | 0 | 70554.45 | 0 | 67594.16 | 0 |
| EIF4G2 | P78344 | 170293.97 | 71308.119 | 241232.36 | 76661.36 | 200118.85 |
| EIF4G3 | O43432-3 | 0 | 0 | 0 | 0 | 0 |
| EIF4H | Q15056-2 | 244052.7 | 329996.8 | 313823.22 | 631366.25 | 265822.66 |
| EIF5 | P55010 | 205115.44 | 301529.44 | 363707.2 | 376544.25 | 286223.22 |
| EIF5A | P63241-2 | 1239996.2 | 1224400.9 | 1310162.5 | 1552137 | 1315061.2 |
| EIF5A | P63241 | 0 | 0 | 31678.373 | 0 | 39242.26 |
| EIF5B | O60841 | 171553.47 | 0 | 199211.86 | 180673.66 | 161938.44 |
| EIF6 | P56537 | 296231.62 | 529680.653 | 424498.34 | 387145.22 | 297268.16 |
| EIPR1 | Q53HC9 | 0 | 0 | 0 | 0 | 0 |
| ELAC2 | Q9BQ52-4 | 0 | 0 | 0 | 0 | 0 |
| ELAC2 | Q9BQ52-2 | 0 | 0 | 0 | 0 | 0 |
| ELANE | P08246 | 0 | 0 | 0 | 0 | 0 |
| ELAVL1 | Q15717 | 264021.75 | 637021.6 | 233506.97 | 300008.38 | 144034.19 |
| ELAVL1 | Q15717-2 | 49746.082 | 53652.973 | 0 | 0 | 0 |
| ELAVL3 | Q14576-2 | 0 | 0 | 0 | 0 | 0 |
| ELAVL4 | P26378-4 | 0 | 0 | 0 | 0 | 0 |
| ELL2 | O00472-2 | 0 | 0 | 0 | 0 | 0 |
| ELMO1 | Q92556 | 0 | 0 | 0 | 0 | 0 |
| ELMO2 | Q96JJ3-3 | 0 | 0 | 0 | 0 | 0 |
| ELMOD2 | Q8IZ81 | 0 | 0 | 0 | 0 | 0 |
| ELN | P15502-10 | 50134.363 | 112875.14 | 53157.46 | 0 | 52772.594 |
| ELOA | Q14241 | 0 | 0 | 0 | 0 | 0 |
| ELOB | Q15370 | 0 | 0 | 156588.145 | 50493.04 | 198913.39 |
| ELOC | Q15369 | 219095.78 | 81443.96 | 377826.7 | 300064.16 | 119452.47 |
| ELOVL1 | Q9BW60-2 | 0 | 0 | 0 | 0 | 0 |
| ELOVL5 | Q9NYP7-2 | 0 | 0 | 0 | 0 | 0 |
| ELP1 | O95163 | 94150.17 | 0 | 0 | 0 | 0 |

| Gene | ID | s3_32 | s3_33 | s4_41 | s4_42 | s4_43 |
| --- | --- | ---: | ---: | ---: | ---: | ---: |
| ELP2 | Q6IA86-2 | 0 | 0 | 0 | 0 | 0 |
| ELP3 | Q9H9T3-2 | 0 | 0 | 0 | 0 | 0 |
| ELP4 | Q96EB1-2 | 0 | 0 | 0 | 0 | 0 |
| EMC1 | Q8N766-2 | 176029.28 | 38680.31 | 43748.117 | 49830.363 | 50970.18 |
| EMC10 | Q5UCC4-2 | 0 | 0 | 0 | 0 | 0 |
| EMC2 | Q15006 | 0 | 60279.953 | 0 | 0 | 0 |
| EMC3 | Q9P0I2-2 | 0 | 0 | 0 | 0 | 0 |
| EMC4 | Q5J8M3 | 0 | 0 | 0 | 0 | 0 |
| EMC7 | Q9NPA0 | 0 | 0 | 0 | 0 | 0 |
| EMC8 | O43402 | 0 | 40644.605 | 0 | 0 | 0 |
| EMD | P50402 | 36649.977 | 35955.16 | 43798.51 | 74006.31 | 0 |
| EMG1 | Q92979 | 0 | 0 | 0 | 0 | 0 |
| EMILIN1 | Q9Y6C2 | 477122.4 | 875908.85 | 392468.07 | 285473.77 | 308779.67 |
| EMILIN2 | Q9BXX0 | 116364.456 | 128602.357 | 74994.91 | 61603.42 | 75091.055 |
| EMILIN3 | Q9NT22 | 224667.63 | 292825.11 | 133285.12 | 223019.772 | 62990.836 |
| EML1 | O00423 | 143768.11 | 0 | 0 | 0 | 127839.8 |
| EML1 | O00423-3 | 0 | 0 | 0 | 0 | 0 |
| EML2 | O95834-2 | 0 | 0 | 0 | 0 | 0 |
| EML3 | Q32P44-2 | 0 | 0 | 0 | 0 | 0 |
| EML4 | Q9HC35 | 149401.47 | 336245.16 | 0 | 0 | 0 |
| EML4 | Q9HC35-2 | 0 | 0 | 0 | 0 | 0 |
| EMP3 | P54852 | 0 | 0 | 0 | 0 | 0 |
| EMSY | Q7Z589-4 | 0 | 0 | 0 | 0 | 0 |
| ENAH | Q8N8S7-2 | 0 | 0 | 0 | 0 | 0 |
| ENDOD1 | O94919 | 88429.718 | 35705.652 | 178482.496 | 83097.46 | 137422.81 |
| ENDOG | Q14249 | 0 | 0 | 0 | 0 | 0 |
| ENG | P17813-2 | 0 | 0 | 0 | 0 | 0 |
| ENGASE | Q8NFI3 | 0 | 0 | 0 | 0 | 0 |
| ENO1 | P06733 | 24812439.16 | 39723320.74 | 28016376.7 | 32661614.25 | 35535497.48 |
| ENO2 | P09104 | 18581890 | 23632078 | 18386396 | 25502024 | 24296030 |
| ENO2 | P09104-2 | 112478.27 | 146051.52 | 229152.33 | 184637.2 | 190904.39 |
| ENO3 | P13929 | 7470818 | 7525155.05 | 19749317.21 | 22881927.31 | 24032871.28 |
| ENOPH1 | Q9UHY7 | 221006.9 | 279908.66 | 236221.05 | 234593.69 | 292539.28 |
| ENOPH1 | Q9UHY7-2 | 0 | 0 | 0 | 0 | 0 |
| ENOSF1 | Q7L5Y1-2 | 0 | 0 | 0 | 0 | 0 |
| ENPEP | Q07075 | 0 | 0 | 0 | 0 | 0 |
| ENPP1 | P22413 | 0 | 31222.895 | 0 | 0 | 0 |
| ENPP2 | Q13822-2 | 0 | 0 | 0 | 0 | 0 |
| ENPP6 | Q6UWR7 | 0 | 0 | 0 | 0 | 81808.46 |
| ENPP7 | Q6UWV6 | 0 | 0 | 0 | 0 | 0 |
| ENSA | O43768-2 | 0 | 0 | 0 | 0 | 0 |
| ENTPD2 | Q9Y5L3-2 | 0 | 0 | 0 | 0 | 0 |
| ENTPD5 | O75356 | 0 | 0 | 0 | 0 | 0 |

| Gene | ID | s3_32 | s3_33 | s4_41 | s4_42 | s4_43 |
|---|---|---|---|---|---|---|
| ENY2 | Q9NPA8-2 | 0 | 0 | 0 | 0 | 0 |
| EOGT | Q5NDL2 | 0 | 0 | 0 | 0 | 0 |
| EOMES | O95936-2 | 0 | 0 | 0 | 0 | 0 |
| EOMES | O95936-4 | 0 | 0 | 0 | 0 | 0 |
| EP300 | Q09472 | 0 | 0 | 0 | 0 | 0 |
| EP400 | Q96L91-2 | 0 | 0 | 0 | 0 | 0 |
| EPB41 | P11171-2 | 140551.375 | 48928.04 | 45016.402 | 0 | 59091.83 |
| EPB41L1 | Q9H4G0-4 | 152868.02 | 275944.47 | 0 | 0 | 105408.234 |
| EPB41L1 | Q9H4G0-2 | 0 | 55810.336 | 0 | 0 | 0 |
| EPB41L2 | O43491 | 605482.15 | 1417772.62 | 444792.03 | 451457.55 | 475929.74 |
| EPB41L2 | O43491-4 | 463009.75 | 1337430.8 | 317379.84 | 358792.8 | 372868.1 |
| EPB41L3 | Q9Y2J2 | 310279.87 | 572892.45 | 284554.716 | 249635.136 | 240015.01 |
| EPB41L3 | Q9Y2J2-2 | 313105.556 | 574205.14 | 284587.24 | 249841.3 | 238288.3 |
| EPB41L3 | Q9Y2J2-4 | 73921.61 | 64082.105 | 60768.832 | 68002.77 | 63408.594 |
| EPB41L5 | Q9HCM4-3 | 0 | 0 | 0 | 0 | 0 |
| EPB42 | P16452-2 | 0 | 0 | 0 | 0 | 0 |
| EPDR1 | Q9UM22-3 | 175021.56 | 0 | 396995.72 | 311023.75 | 228281.75 |
| EPHA2 | P29317 | 0 | 0 | 0 | 0 | 0 |
| EPHA4 | P54764-2 | 0 | 0 | 0 | 0 | 0 |
| EPHA7 | Q15375-2 | 0 | 0 | 0 | 0 | 0 |
| EPHB2 | P29323-2 | 83191.39 | 0 | 0 | 0 | 0 |
| EPHB3 | P54753 | 0 | 330497.62 | 0 | 0 | 0 |
| EPHB4 | P54760 | 0 | 328295.6 | 0 | 0 | 0 |
| EPHX1 | P07099 | 152666.815 | 41422.89 | 123676.12 | 0 | 158170.12 |
| EPHX2 | P34913-2 | 0 | 0 | 0 | 0 | 0 |
| EPM2A | O95278-2 | 0 | 0 | 0 | 0 | 0 |
| EPM2A | O95278-4 | 0 | 0 | 0 | 0 | 0 |
| EPM2AIP1 | Q7L775 | 47390.855 | 44530.43 | 0 | 0 | 104304.44 |
| EPN1 | Q9Y6I3-1 | 0 | 0 | 0 | 0 | 0 |
| EPN1 | Q9Y6I3 | 84890.56 | 103218.266 | 0 | 0 | 0 |
| EPPK1 | P58107 | 438911.065 | 176301.503 | 752482.04 | 374996.2 | 517162.44 |
| EPRS1 | P07814 | 206378.31 | 549609.477 | 296644.03 | 0 | 188567.73 |
| EPS15 | P42566 | 182834.356 | 86498.41 | 69460.64 | 0 | 0 |
| EPS15L1 | Q9UBC2-2 | 52041.273 | 48033.605 | 44518.594 | 50236.4 | 51407.195 |
| EPS8 | Q12929 | 0 | 0 | 0 | 0 | 0 |
| EPYC | Q99645 | 52493.71 | 1726830.584 | 0 | 0 | 0 |
| ERAP1 | Q9NZ08-2 | 153349.56 | 0 | 134323.11 | 0 | 127103.15 |
| ERAP2 | Q6P179 | 0 | 0 | 0 | 0 | 0 |
| ERBB2 | P04626-4 | 0 | 0 | 0 | 0 | 0 |
| ERBB2 | P04626-2 | 0 | 0 | 0 | 0 | 0 |
| ERBIN | Q96RT1-2 | 0 | 0 | 0 | 0 | 0 |
| ERC1 | Q8IUD2-2 | 0 | 0 | 0 | 0 | 0 |
| ERCC2 | P18074 | 22335.896 | 20670.717 | 0 | 0 | 0 |

| Gene | ID | s3_32 | s3_33 | s4_41 | s4_42 | s4_43 |
|---|---|---|---|---|---|---|
| ERCC3 | P19447 | 0 | 0 | 0 | 0 | 0 |
| ERCC4 | Q92889 | 0 | 0 | 0 | 0 | 0 |
| ERF | P50548-2 | 0 | 0 | 0 | 0 | 0 |
| ERG | P11308-5 | 0 | 0 | 0 | 0 | 0 |
| ERG28 | Q9UKR5 | 0 | 0 | 0 | 0 | 0 |
| ERGIC1 | Q969X5-2 | 148465.34 | 0 | 0 | 58357.93 | 0 |
| ERGIC1 | Q969X5 | 0 | 0 | 0 | 0 | 0 |
| ERGIC2 | Q96RQ1 | 0 | 34002.465 | 0 | 0 | 0 |
| ERGIC3 | Q9Y282-2 | 0 | 0 | 0 | 0 | 0 |
| ERH | P84090 | 80040.74 | 615885.83 | 0 | 0 | 0 |
| ERI3 | O43414-2 | 0 | 0 | 0 | 0 | 121081.14 |
| ERLEC1 | Q96DZ1-2 | 0 | 53002.574 | 0 | 0 | 0 |
| ERLIN1 | O75477 | 101154.106 | 110890.039 | 98803.704 | 70995.42 | 72823.99 |
| ERLIN2 | O94905 | 230496.207 | 112956.49 | 225104.76 | 90874.516 | 217782.135 |
| ERMP1 | Q7Z2K6 | 38382.914 | 35732.363 | 0 | 0 | 0 |
| ERO1A | Q96HE7 | 0 | 251126.61 | 104345.01 | 0 | 0 |
| ERP29 | P30040 | 368574.53 | 389484.12 | 0 | 507025.12 | 338783.53 |
| ERP44 | Q9BS26 | 174877.8 | 582065.75 | 178780.67 | 294974.9 | 120966.91 |
| ESD | P10768 | 361065.3 | 769630.4 | 546429.7 | 873925.763 | 493156.256 |
| ESF1 | Q9H501 | 0 | 0 | 0 | 0 | 0 |
| ESS2 | Q96DF8 | 0 | 36478.883 | 0 | 0 | 0 |
| ESYT1 | Q9BSJ8-2 | 312304.395 | 322115.45 | 446774.586 | 105913.051 | 361095.202 |
| ESYT2 | A0FGR8-6 | 84595.555 | 75538.43 | 69303.99 | 23764.373 | 0 |
| ETF1 | P62495-2 | 357097.7 | 242559.89 | 247248.69 | 0 | 238552.62 |
| ETFA | P13804 | 462248.16 | 988659.7 | 664423 | 992522.75 | 337030.47 |
| ETFA | P13804-2 | 0 | 0 | 0 | 0 | 0 |
| ETFB | P38117-2 | 0 | 0 | 0 | 0 | 0 |
| ETFDH | Q16134 | 0 | 0 | 162050.72 | 0 | 140363.08 |
| ETFDH | Q16134-3 | 0 | 0 | 0 | 0 | 0 |
| ETHE1 | O95571 | 67124.125 | 0 | 0 | 0 | 101049.195 |
| EVA1B | Q9NVM1 | 0 | 0 | 0 | 0 | 0 |
| EVI5L | Q96CN4-2 | 0 | 0 | 0 | 0 | 0 |
| EVPL | Q92817 | 78378.34 | 0 | 0 | 0 | 0 |
| EWSR1 | Q01844-3 | 85177.48 | 258809.35 | 27527.24 | 26941.068 | 25387.133 |
| EXOC1 | Q9NV70-2 | 0 | 0 | 0 | 0 | 0 |
| EXOC2 | Q96KP1 | 0 | 0 | 0 | 0 | 0 |
| EXOC3 | O60645 | 0 | 0 | 0 | 0 | 0 |
| EXOC4 | Q96A65 | 0 | 0 | 0 | 0 | 0 |
| EXOC5 | O00471 | 0 | 0 | 0 | 0 | 0 |
| EXOC6B | Q9Y2D4 | 0 | 0 | 0 | 0 | 0 |
| EXOC7 | Q9UPT5-1 | 0 | 0 | 126464.086 | 0 | 0 |
| EXOC8 | Q8IYI6 | 0 | 0 | 0 | 0 | 0 |
| EXOG | Q9Y2C4-3 | 0 | 0 | 0 | 0 | 0 |

| Gene | ID | s3_32 | s3_33 | s4_41 | s4_42 | s4_43 |
|---|---|---|---|---|---|---|
| EXOSC1 | Q9Y3B2 | 0 | 0 | 0 | 0 | 0 |
| EXOSC10 | Q01780 | 0 | 0 | 0 | 0 | 0 |
| EXOSC2 | Q13868 | 0 | 0 | 0 | 0 | 78922.555 |
| EXOSC2 | Q13868-2 | 0 | 0 | 0 | 0 | 0 |
| EXOSC3 | Q9NQT5 | 0 | 0 | 0 | 0 | 0 |
| EXOSC4 | Q9NPD3 | 0 | 0 | 0 | 0 | 0 |
| EXOSC5 | Q9NQT4 | 0 | 0 | 0 | 0 | 99435.945 |
| EXOSC6 | Q5RKV6 | 0 | 0 | 0 | 0 | 0 |
| EXOSC7 | Q15024 | 0 | 0 | 0 | 0 | 0 |
| EXOSC8 | Q96B26 | 83480.51 | 0 | 0 | 0 | 65102.582 |
| EXOSC9 | Q06265-2 | 0 | 0 | 0 | 0 | 0 |
| EXPH5 | Q8NEV8-2 | 0 | 0 | 0 | 0 | 0 |
| EXT1 | Q16394 | 0 | 0 | 0 | 0 | 0 |
| EXT2 | Q93063-2 | 0 | 0 | 0 | 0 | 0 |
| EXTL2 | Q9UBQ6 | 0 | 0 | 0 | 0 | 0 |
| EYA3 | Q99504-5 | 0 | 0 | 0 | 0 | 0 |
| EYA3 | Q99504-2 | 0 | 0 | 0 | 0 | 0 |
| EYA4 | O95677-2 | 0 | 0 | 0 | 0 | 0 |
| EZH2 | Q15910-2 | 0 | 0 | 0 | 0 | 0 |
| EZR | P15311 | 1000780.75 | 691043.68 | 855550.45 | 575431.75 | 888299.4 |
| F10 | P00742 | 0 | 0 | 0 | 0 | 0 |
| F13A1 | P00488 | 836222.311 | 490508.11 | 327570.29 | 99692.77 | 386933.35 |
| F2 | P00734 | 35307.812 | 229776.81 | 0 | 0 | 0 |
| F8A1 | P23610 | 0 | 0 | 0 | 0 | 0 |
| FABP1 | P07148 | 0 | 0 | 0 | 0 | 71908.73 |
| FABP3 | P05413 | 135834.39 | 193332.58 | 573585.8 | 1016951.94 | 635453.56 |
| FABP4 | P15090 | 272513.47 | 414738.28 | 1215927.2 | 1054622 | 1042351.44 |
| FABP5 | Q01469 | 194689.02 | 1786123.4 | 388766.03 | 266678.03 | 308090.2 |
| FABP7 | O15540 | 89614.32 | 0 | 0 | 0 | 0 |
| FADD | Q13158 | 0 | 0 | 0 | 0 | 0 |
| FAF1 | Q9UNN5 | 0 | 0 | 0 | 0 | 0 |
| FAF2 | Q96CS3 | 37551.656 | 23947.371 | 0 | 0 | 0 |
| FAH | P16930 | 305452.72 | 0 | 0 | 0 | 523501.78 |
| FAHD1 | Q6P587 | 687470.3 | 0 | 776853.2 | 932686.3 | 576878.6 |
| FAHD1 | Q6P587-2 | 0 | 0 | 0 | 0 | 0 |
| FAHD2A | Q96GK7 | 89209.75 | 0 | 113108.25 | 0 | 81073.97 |
| FAHD2B | Q6P2I3 | 89000.84 | 0 | 113912.77 | 0 | 80619.3 |
| FAM107B | Q9H098 | 0 | 0 | 0 | 0 | 0 |
| FAM114A1 | Q8IWE2 | 221928.56 | 345771.47 | 266171.16 | 357352.62 | 189286.34 |
| FAM114A1 | Q8IWE2-2 | 0 | 0 | 0 | 0 | 0 |
| FAM114A2 | Q9NRY5 | 0 | 0 | 0 | 0 | 144598.23 |
| FAM118B | Q9BPY3 | 0 | 0 | 0 | 0 | 0 |
| FAM120A | Q9NZB2-4 | 27576.66 | 0 | 0 | 0 | 0 |

| Gene | ID | s3_32 | s3_33 | s4_41 | s4_42 | s4_43 |
|---|---|---|---|---|---|---|
| FAM120C | Q9NX05 | 0 | 0 | 0 | 0 | 0 |
| FAM126A | Q9BYI3-3 | 0 | 0 | 0 | 0 | 0 |
| FAM160B1 | Q5W0V3-2 | 0 | 0 | 0 | 0 | 0 |
| FAM162A | Q96A26 | 0 | 0 | 0 | 0 | 0 |
| FAM168A | Q92567-2 | 0 | 0 | 0 | 0 | 0 |
| FAM168B | A1KXE4-2 | 0 | 0 | 0 | 0 | 0 |
| FAM169A | Q9Y6X4 | 0 | 0 | 0 | 0 | 0 |
| FAM171A1 | Q5VUB5 | 0 | 0 | 0 | 0 | 0 |
| FAM171A2 | A8MVW0 | 0 | 0 | 0 | 0 | 0 |
| FAM172A | Q8WUF8-2 | 0 | 0 | 0 | 0 | 0 |
| FAM177A1 | Q8N128-2 | 0 | 0 | 0 | 0 | 0 |
| FAM180B | Q6P0A1 | 0 | 0 | 0 | 0 | 0 |
| FAM186B | Q8IYM0-2 | 0 | 0 | 0 | 0 | 0 |
| FAM20B | O75063 | 0 | 0 | 0 | 0 | 0 |
| FAM210A | Q96ND0 | 0 | 0 | 0 | 0 | 0 |
| FAM234A | Q9H0X4-2 | 0 | 0 | 0 | 0 | 0 |
| FAM3C | Q92520 | 361012.243 | 116735.39 | 378010.9 | 85028.016 | 224436.28 |
| FAM50A | Q14320 | 0 | 0 | 0 | 0 | 0 |
| FAM8A1 | Q9UBU6 | 0 | 0 | 0 | 0 | 0 |
| FAM91A1 | Q658Y4 | 0 | 0 | 0 | 0 | 0 |
| FAM98A | Q8NCA5 | 0 | 79727.68 | 0 | 0 | 0 |
| FAM98B | Q52LJ0-1 | 115023.07 | 0 | 0 | 0 | 148432.64 |
| FAM98B | Q52LJ0 | 0 | 0 | 0 | 0 | 0 |
| FAP | Q12884 | 0 | 0 | 89555.54 | 0 | 103262.164 |
| FAP | Q12884-2 | 0 | 0 | 0 | 0 | 0 |
| FARP1 | Q9Y4F1 | 0 | 203644.937 | 0 | 0 | 0 |
| FARP1 | Q9Y4F1-2 | 0 | 0 | 0 | 0 | 0 |
| FARSA | Q9Y285 | 172103.89 | 391424.1 | 226895.9 | 247981.89 | 189121.38 |
| FARSA | Q9Y285-2 | 0 | 0 | 0 | 0 | 0 |
| FARSB | Q9NSD9 | 135181 | 205194.78 | 214199.88 | 255470.58 | 189558.6 |
| FASN | P49327 | 353229.87 | 592127.115 | 286511.84 | 0 | 233513.75 |
| FAT3 | Q8TDW7-1 | 0 | 0 | 0 | 0 | 0 |
| FAT4 | Q6V0I7 | 0 | 0 | 0 | 0 | 0 |
| FAT4 | Q6V0I7-3 | 0 | 19897.203 | 0 | 0 | 0 |
| FAU | P62861 | 0 | 0 | 0 | 0 | 0 |
| FBF1 | Q8TES7-2 | 0 | 0 | 0 | 0 | 0 |
| FBL | P22087 | 318837.835 | 1297257.87 | 471963.1 | 95538.055 | 476410.39 |
| FBLIM1 | Q8WUP2-3 | 0 | 0 | 0 | 0 | 0 |
| FBLN1 | P23142 | 583646.64 | 912249.14 | 515014.802 | 76875.12 | 419538.96 |
| FBLN1 | P23142-4 | 556695.24 | 1013822.75 | 496717.26 | 511718.09 | 543133.91 |
| FBLN2 | P98095-2 | 419993.376 | 289107.09 | 0 | 0 | 0 |
| FBLN5 | Q9UBX5 | 135882.61 | 176841.5 | 56175.09 | 58267.613 | 0 |
| FBLN7 | Q53RD9-2 | 0 | 0 | 0 | 0 | 0 |

| Gene | ID | s3_32 | s3_33 | s4_41 | s4_42 | s4_43 |
|---|---|---|---|---|---|---|
| FBLN7 | Q53RD9-3 | 0 | 45200.03 | 0 | 0 | 0 |
| FBN1 | P35555 | 134287.42 | 181098.35 | 221811.89 | 163837.48 | 282916.41 |
| FBN2 | P35556 | 124318.92 | 382150.626 | 155825.66 | 188741.72 | 157814.686 |
| FBN3 | Q75N90 | 45830.227 | 124129.86 | 0 | 0 | 0 |
| FBP1 | P09467 | 0 | 0 | 0 | 0 | 0 |
| FBP2 | O00757 | 149595.81 | 0 | 438187.78 | 642654.56 | 474949.53 |
| FBXL12 | Q9NXK8-2 | 0 | 0 | 0 | 0 | 0 |
| FBXL18 | Q96ME1-4 | 0 | 0 | 0 | 0 | 0 |
| FBXO22 | Q8NEZ5 | 0 | 0 | 0 | 0 | 0 |
| FBXO22 | Q8NEZ5-2 | 0 | 0 | 0 | 0 | 0 |
| FBXW12 | Q6X9E4-2 | 0 | 0 | 0 | 0 | 0 |
| FBXW8 | Q8N3Y1-2 | 0 | 0 | 0 | 0 | 0 |
| FCGBP | Q9Y6R7 | 0 | 0 | 0 | 0 | 0 |
| FCGRT | P55899 | 123334.77 | 0 | 156451.97 | 0 | 141635.72 |
| FCHSD1 | Q86WN1-3 | 0 | 0 | 0 | 0 | 0 |
| FCN1 | O00602 | 0 | 0 | 0 | 0 | 0 |
| FDFT1 | P37268-5 | 0 | 0 | 0 | 0 | 0 |
| FDPS | P14324-2 | 0 | 0 | 0 | 0 | 48271.418 |
| FDX1 | P10109 | 0 | 0 | 0 | 0 | 0 |
| FDX2 | Q6P4F2 | 0 | 0 | 0 | 0 | 0 |
| FECH | P22830-2 | 0 | 0 | 0 | 0 | 0 |
| FEN1 | P39748 | 126013.69 | 326957.2 | 152948.81 | 0 | 120107.92 |
| FER | P16591-2 | 0 | 0 | 0 | 0 | 0 |
| FERMT2 | Q96AC1-3 | 187766.78 | 370982.94 | 180750.52 | 0 | 154287.69 |
| FERMT2 | Q96AC1-2 | 0 | 0 | 0 | 0 | 0 |
| FERMT3 | Q86UX7-2 | 0 | 0 | 0 | 0 | 0 |
| FGA | P02671-2 | 565135.66 | 474939.42 | 597358.47 | 780693.46 | 699374.69 |
| FGA | P02671 | 81551.95 | 74225.98 | 53372.293 | 69009.77 | 48369.39 |
| FGB | P02675 | 1008813.43 | 906909.95 | 1088361.17 | 1275338.904 | 1145149.19 |
| FGF2 | P09038-1 | 0 | 0 | 0 | 0 | 0 |
| FGG | P02679-2 | 685231.17 | 804302.83 | 583818.11 | 660516.1 | 428503.69 |
| FGGY | Q96C11-3 | 0 | 0 | 0 | 0 | 0 |
| FGL2 | Q14314 | 0 | 0 | 0 | 0 | 0 |
| FH | P07954-2 | 390593 | 1030555.44 | 657653 | 837738 | 361268.25 |
| FHL1 | Q13642-1 | 549389.06 | 2461608.48 | 1065252.75 | 2659229.17 | 1683583.27 |
| FHL2 | Q14192 | 0 | 0 | 0 | 0 | 0 |
| FHL3 | Q13643 | 107250.18 | 84168.97 | 92475.18 | 115662.16 | 198682.1 |
| FHOD1 | Q9Y613 | 0 | 0 | 0 | 0 | 0 |
| FIBIN | Q8TAL6 | 0 | 0 | 0 | 0 | 0 |
| FIBP | O43427-2 | 0 | 0 | 0 | 0 | 0 |
| FILIP1 | Q7Z7B0-2 | 0 | 0 | 0 | 0 | 0 |
| FIP1L1 | Q6UN15-3 | 0 | 328238.4 | 0 | 0 | 0 |
| FIP1L1 | Q6UN15-5 | 0 | 102450.625 | 0 | 0 | 0 |

| Gene | ID | s3_32 | s3_33 | s4_41 | s4_42 | s4_43 |
|---|---|---|---|---|---|---|
| FIS1 | Q9Y3D6 | 0 | 0 | 0 | 0 | 89164.4 |
| FITM1 | A5D6W6 | 0 | 0 | 0 | 0 | 0 |
| FITM2 | Q8N6M3 | 0 | 0 | 0 | 0 | 0 |
| FKBP10 | Q96AY3 | 1040973.1 | 2496205.31 | 0 | 365679.16 | 493861.1 |
| FKBP11 | Q9NYL4-2 | 0 | 46389.63 | 0 | 0 | 48882.547 |
| FKBP14 | Q9NWM8 | 0 | 0 | 0 | 0 | 0 |
| FKBP15 | Q5T1M5-2 | 0 | 0 | 0 | 0 | 0 |
| FKBP15 | Q5T1M5 | 0 | 52413.55 | 0 | 0 | 0 |
| FKBP1A | P62942 | 200349.27 | 0 | 624860.56 | 334468.9 | 590775.7 |
| FKBP2 | P26885 | 359961.56 | 0 | 449201.1 | 407359.97 | 432231.38 |
| FKBP3 | Q00688 | 0 | 479630.34 | 0 | 0 | 0 |
| FKBP4 | Q02790 | 617580.9 | 444430.72 | 503041.7 | 576879.3 | 393750.56 |
| FKBP5 | Q13451 | 462052.66 | 610914.1 | 183301.84 | 144013.64 | 205529.23 |
| FKBP7 | Q9Y680-3 | 97148.195 | 453597.72 | 143397.88 | 248924.17 | 0 |
| FKBP8 | Q14318-2 | 64081.13 | 118275.08 | 50141.684 | 55679.445 | 59554.285 |
| FKBP9 | O95302 | 600740.5 | 1279681.02 | 629439.25 | 739996.5 | 496712.16 |
| FKBP9 | O95302-3 | 0 | 0 | 0 | 0 | 0 |
| FLAD1 | Q8NFF5-2 | 0 | 0 | 0 | 0 | 0 |
| FLCN | Q8NFG4 | 0 | 0 | 0 | 0 | 0 |
| FLG | P20930 | 0 | 0 | 0 | 0 | 0 |
| FLG2 | Q5D862 | 0 | 0 | 0 | 0 | 0 |
| FLI1 | Q01543-2 | 0 | 0 | 0 | 0 | 0 |
| FLII | Q13045-2 | 121921.69 | 0 | 188296.86 | 0 | 118990.99 |
| FLII | Q13045-3 | 0 | 0 | 50218.863 | 54374.777 | 58006.418 |
| FLNA | P21333-2 | 1221558.1 | 2084190.836 | 983697.44 | 774556 | 789230.51 |
| FLNB | O75369-2 | 830690.143 | 1234261.717 | 998644.912 | 964009.4 | 993122.455 |
| FLNB | O75369-8 | 208919.69 | 259593.95 | 363521.72 | 429760.88 | 381137.1 |
| FLNC | Q14315 | 2523226.73 | 2491590.72 | 3285092.22 | 3174081 | 2805072.03 |
| FLNC | Q14315-2 | 1343530.38 | 1043005.1 | 1906949.13 | 2649369.56 | 2073732.6 |
| FLOT1 | O75955 | 29525.357 | 76010.6 | 163363.846 | 84281.363 | 64065.492 |
| FLOT2 | Q14254 | 45416.4 | 47003.88 | 87666.31 | 79451.83 | 64010.402 |
| FLRT2 | O43155 | 0 | 27572.05 | 0 | 0 | 0 |
| FLVCR1 | Q9Y5Y0-2 | 0 | 0 | 0 | 0 | 0 |
| FLVCR2 | Q9UPI3 | 28699.814 | 0 | 35022.64 | 0 | 0 |
| FMNL2 | Q96PY5-3 | 0 | 0 | 0 | 0 | 0 |
| FMNL3 | Q8IVF7-2 | 0 | 0 | 0 | 0 | 0 |
| FMOD | Q06828 | 776057.58 | 1596875.96 | 1684952.376 | 2772652.09 | 2248341.93 |
| FMR1 | Q06787-3 | 88150.01 | 0 | 0 | 0 | 69033.32 |
| FMR1 | Q06787-2 | 0 | 53236.113 | 0 | 0 | 0 |
| FN1 | P02751-1 | 974752.83 | 1491680.8 | 600980.35 | 538200.01 | 548496.908 |
| FN1 | P02751 | 332617.06 | 643928.94 | 228332.53 | 212693.64 | 244568.95 |
| FN1 | P02751-10 | 334313.66 | 642218.3 | 228332.53 | 212629.92 | 244092.42 |
| FN3K | Q9H479 | 0 | 0 | 0 | 0 | 0 |

| Gene | ID | s3_32 | s3_33 | s4_41 | s4_42 | s4_43 |
|---|---|---|---|---|---|---|
| FN3KRP | Q9HA64 | 0 | 0 | 80352.94 | 0 | 131793.19 |
| FNBP1 | Q96RU3-2 | 0 | 0 | 0 | 0 | 0 |
| FNBP1L | Q5T0N5-2 | 0 | 0 | 0 | 0 | 0 |
| FNBP4 | Q8N3X1-2 | 0 | 0 | 0 | 0 | 0 |
| FNDC1 | Q4ZHG4 | 514353.95 | 107520.84 | 141492.48 | 147513.19 | 649134.72 |
| FNDC1 | Q4ZHG4-2 | 86124.95 | 0 | 0 | 0 | 0 |
| FNDC3A | Q9Y2H6-2 | 29946.88 | 36842.066 | 28536.877 | 0 | 0 |
| FNDC3B | Q53EP0 | 36449.164 | 49145.48 | 0 | 0 | 0 |
| FNTA | P49354 | 80688.555 | 0 | 119756.01 | 132314.55 | 85848.89 |
| FNTB | P49356 | 0 | 0 | 0 | 0 | 0 |
| FNTB | P49356-2 | 0 | 0 | 0 | 0 | 0 |
| FOCAD | Q5VW36 | 0 | 0 | 0 | 0 | 0 |
| FOXC1 | Q12948 | 0 | 0 | 0 | 0 | 0 |
| FOXK1 | P85037 | 0 | 118092.98 | 0 | 0 | 0 |
| FOXK1 | P85037-2 | 0 | 0 | 0 | 0 | 0 |
| FOXM1 | Q08050-2 | 0 | 0 | 0 | 0 | 0 |
| FOXO3 | O43524-2 | 0 | 0 | 0 | 0 | 0 |
| FOXP1 | Q9H334-4 | 0 | 0 | 0 | 0 | 0 |
| FOXP2 | O15409-4 | 0 | 0 | 0 | 0 | 0 |
| FOXP4 | Q8IVH2-2 | 0 | 0 | 0 | 0 | 0 |
| FRAS1 | Q86XX4-2 | 18435.607 | 37073.92 | 0 | 0 | 0 |
| FREM1 | Q5H8C1 | 0 | 0 | 0 | 0 | 0 |
| FREM2 | Q5SZK8-2 | 0 | 0 | 0 | 0 | 0 |
| FREM2 | Q5SZK8 | 46064.26 | 51937.05 | 0 | 0 | 0 |
| FRG1 | Q14331 | 0 | 0 | 0 | 0 | 0 |
| FRMD3 | A2A2Y4-2 | 0 | 0 | 0 | 0 | 0 |
| FRMD4A | Q9P2Q2 | 0 | 0 | 0 | 0 | 0 |
| FRY | Q5TBA9 | 0 | 0 | 0 | 0 | 0 |
| FRYL | O94915 | 0 | 0 | 0 | 0 | 0 |
| FRZB | Q92765 | 0 | 0 | 0 | 0 | 0 |
| FSCN1 | Q16658 | 3340309.2 | 3117901.41 | 2413384.914 | 1449587.53 | 2949926.42 |
| FSCN2 | O14926-2 | 0 | 0 | 38380.27 | 0 | 53875.41 |
| FSD1 | Q9BTV5 | 0 | 0 | 0 | 0 | 0 |
| FSD1L | Q9BXM9-2 | 0 | 0 | 0 | 0 | 0 |
| FSD2 | A1L4K1-2 | 0 | 0 | 0 | 0 | 0 |
| FSTL1 | Q12841-2 | 0 | 0 | 0 | 0 | 0 |
| FTH1 | P02794 | 113995.266 | 771630.5 | 195053.02 | 304750.84 | 0 |
| FTL | P02792 | 333191.12 | 1001498.5 | 309370.97 | 455724.9 | 203551.83 |
| FTO | Q9C0B1 | 156786.39 | 387213.7 | 137131.4 | 0 | 147936.88 |
| FTSJ3 | Q8IY81 | 0 | 46827.945 | 0 | 0 | 0 |
| FUBP1 | Q96AE4 | 376443.44 | 659955.27 | 333367.84 | 256599.33 | 340859.66 |
| FUBP1 | Q96AE4-2 | 376443.44 | 649698.37 | 333367.84 | 256599.33 | 340859.66 |
| FUBP3 | Q96I24 | 110784.92 | 780207.88 | 0 | 0 | 0 |

| Gene | ID | s3_32 | s3_33 | s4_41 | s4_42 | s4_43 |
|---|---|---|---|---|---|---|
| FUCA1 | P04066 | 0 | 0 | 0 | 0 | 0 |
| FUCA2 | Q9BTY2-2 | 0 | 0 | 0 | 0 | 0 |
| FUNDC2 | Q9BWH2 | 0 | 0 | 0 | 0 | 0 |
| FUS | P35637-2 | 409805.63 | 1109082.957 | 283464.7 | 249210.17 | 229414.56 |
| FUT11 | Q495W5-2 | 0 | 0 | 0 | 0 | 81859.11 |
| FXN | Q16595 | 0 | 0 | 0 | 0 | 0 |
| FXR1 | P51114 | 186270.94 | 324733.28 | 286793.087 | 264063.017 | 183651.04 |
| FXR1 | P51114-2 | 0 | 0 | 0 | 0 | 0 |
| FXR2 | P51116 | 0 | 0 | 0 | 0 | 0 |
| FYCO1 | Q9BQS8-4 | 0 | 0 | 0 | 0 | 0 |
| FYN | P06241 | 0 | 0 | 0 | 0 | 0 |
| FYTTD1 | Q96QD9-2 | 0 | 0 | 0 | 0 | 0 |
| FYTTD1 | Q96QD9 | 66784.984 | 0 | 0 | 0 | 0 |
| FZD2 | Q14332 | 0 | 0 | 0 | 0 | 0 |
| G3BP1 | Q13283 | 327576.75 | 824461.06 | 347332.78 | 660362.7 | 235772.2 |
| G3BP2 | Q9UN86 | 330084.78 | 282442.72 | 375513.1 | 505282.4 | 291130.16 |
| G3BP2 | Q9UN86-2 | 0 | 0 | 0 | 0 | 0 |
| G6PC3 | Q9BUM1 | 39587.934 | 50204.836 | 0 | 0 | 0 |
| G6PD | P11413-2 | 165112.22 | 489119.4 | 139129.77 | 0 | 110225.01 |
| GAA | P10253 | 156954.6 | 530056.56 | 0 | 0 | 0 |
| GAB1 | Q13480-2 | 0 | 0 | 0 | 0 | 0 |
| GABARAPL2 | P60520 | 0 | 0 | 0 | 0 | 0 |
| GABPA | Q06546 | 89415.48 | 0 | 0 | 0 | 88307.25 |
| GABPB1 | Q06547-2 | 0 | 0 | 0 | 0 | 0 |
| GADD45GIP1 | Q8TAE8 | 0 | 0 | 0 | 0 | 0 |
| GAK | O14976-2 | 0 | 17984.916 | 0 | 148474.9 | 0 |
| GALC | P54803 | 0 | 0 | 0 | 0 | 0 |
| GALC | P54803-4 | 0 | 0 | 0 | 0 | 0 |
| GALE | Q14376 | 112611.47 | 0 | 148703.73 | 0 | 123405.47 |
| GALK1 | P51570-2 | 114407.08 | 577197.56 | 172117.33 | 0 | 100858.4 |
| GALM | Q96C23 | 76632.555 | 0 | 141905.44 | 208279.69 | 184506.72 |
| GALNS | P34059 | 0 | 0 | 0 | 0 | 0 |
| GALNT1 | Q10472 | 0 | 25831.473 | 0 | 0 | 0 |
| GALNT2 | Q10471-2 | 0 | 0 | 0 | 0 | 0 |
| GALNT2 | Q10471 | 52064.992 | 65904.06 | 55924.754 | 40556.297 | 44469.754 |
| GALT | P07902 | 0 | 0 | 0 | 0 | 0 |
| GAMT | Q14353 | 195240.53 | 0 | 461352.7 | 1099790.5 | 304252.22 |
| GANAB | Q14697 | 720336.06 | 1197271.495 | 767347.39 | 429064.88 | 755106.7 |
| GANAB | Q14697-2 | 720335.25 | 1144931.193 | 675024.7 | 429064.4 | 695039.4 |
| GAP43 | P17677-2 | 0 | 628447 | 0 | 0 | 0 |
| GAPDH | P04406 | 8620262.55 | 39937998.36 | 15490201.46 | 18683131.03 | 12853216.96 |
| GAPDHS | O14556 | 0 | 0 | 0 | 0 | 0 |
| GAPVD1 | Q14C86-2 | 0 | 0 | 0 | 0 | 0 |

| Gene | ID | s3_32 | s3_33 | s4_41 | s4_42 | s4_43 |
|---|---|---|---|---|---|---|
| GAR1 | Q9NY12-2 | 0 | 0 | 0 | 0 | 0 |
| GARS1 | P41250 | 494491.38 | 303165.84 | 450664.56 | 293842.4 | 691259.44 |
| GART | P22102 | 322745 | 511548.94 | 364533.28 | 326815.3 | 376881.7 |
| GAS1 | P54826 | 0 | 0 | 0 | 0 | 0 |
| GAS2 | O43903 | 358304.3 | 1245385.66 | 0 | 0 | 277934.22 |
| GAS2L3 | Q86XJ1 | 0 | 0 | 0 | 0 | 0 |
| GATAD1 | Q8WUU5 | 0 | 0 | 0 | 0 | 0 |
| GATAD2A | Q86YP4-2 | 0 | 0 | 0 | 0 | 0 |
| GATAD2B | Q8WXI9 | 0 | 0 | 0 | 0 | 0 |
| GATD1 | Q8NB37 | 0 | 0 | 0 | 0 | 0 |
| GATD1 | Q8NB37-2 | 0 | 0 | 0 | 0 | 0 |
| GATD3B | A0A0B4J2D5 | 296577.28 | 644463.06 | 588176.5 | 527507.75 | 273362.3 |
| GATD3B | A0A0B4J2D5-2 | 0 | 0 | 0 | 42134.285 | 40414.824 |
| GATM | P50440-2 | 531388.06 | 0 | 569240.5 | 396195.78 | 579055.25 |
| GBA | P04062-2 | 0 | 0 | 0 | 0 | 0 |
| GBE1 | Q04446 | 0 | 0 | 0 | 0 | 0 |
| GBF1 | Q92538-2 | 77725.18 | 35146.812 | 0 | 25134.965 | 0 |
| GBP1 | P32455 | 0 | 0 | 0 | 0 | 0 |
| GBP3 | Q9H0R5-4 | 0 | 0 | 0 | 0 | 0 |
| GC | P02774-3 | 204405.8 | 421606.9 | 215024.9 | 472986.53 | 276563.84 |
| GCA | P28676 | 0 | 0 | 0 | 0 | 0 |
| GCDH | Q92947 | 0 | 231473.6 | 267218.25 | 0 | 166224.78 |
| GCHFR | P30047-2 | 0 | 0 | 0 | 0 | 0 |
| GCLC | P48506 | 0 | 0 | 0 | 0 | 0 |
| GCLM | P48507-2 | 0 | 0 | 0 | 0 | 0 |
| GCN1 | Q92616 | 170445.658 | 28940.855 | 38719.71 | 29066.828 | 87083.195 |
| GCSH | P23434 | 0 | 0 | 0 | 0 | 0 |
| GDF5 | P43026 | 0 | 0 | 0 | 0 | 0 |
| GDI1 | P31150 | 1292594.6 | 1204187.1 | 1076075.8 | 869992.75 | 1012662.8 |
| GDI2 | P50395 | 1123058.1 | 1581327.2 | 1138987.5 | 1019061.7 | 789651.6 |
| GDPD1 | Q8N9F7-2 | 0 | 0 | 0 | 0 | 0 |
| GEMIN4 | P57678 | 0 | 23127.307 | 0 | 0 | 0 |
| GEMIN5 | Q8TEQ6 | 0 | 0 | 0 | 0 | 0 |
| GET3 | O43681 | 565104.5 | 944744.25 | 570828.06 | 412110.84 | 216626.44 |
| GET4 | Q7L5D6 | 0 | 0 | 0 | 0 | 85583.11 |
| GET4 | Q7L5D6-2 | 0 | 0 | 0 | 0 | 0 |
| GFM1 | Q96RP9-2 | 0 | 0 | 0 | 0 | 126909.37 |
| GFM2 | Q969S9-2 | 0 | 0 | 0 | 0 | 0 |
| GFPT1 | Q06210-2 | 313539.5 | 664232.79 | 257980.45 | 0 | 208528.25 |
| GFPT2 | O94808 | 109760.9 | 0 | 0 | 0 | 0 |
| GFRA1 | P56159-2 | 0 | 0 | 0 | 0 | 0 |
| GGA1 | Q9UJY5-3 | 0 | 0 | 0 | 0 | 0 |
| GGA1 | Q9UJY5-2 | 0 | 0 | 0 | 0 | 0 |

| Gene | ID | s3_32 | s3_33 | s4_41 | s4_42 | s4_43 |
|---|---|---|---|---|---|---|
| GGA2 | Q9UJY4 | 0 | 0 | 0 | 0 | 0 |
| GGACT | Q9BVM4 | 0 | 0 | 0 | 0 | 0 |
| GGCT | O75223 | 0 | 0 | 0 | 0 | 98937.06 |
| GGCX | P38435-2 | 0 | 0 | 0 | 0 | 0 |
| GGH | Q92820 | 180941.36 | 464411.94 | 130313.27 | 0 | 95065.84 |
| GGT5 | P36269-2 | 0 | 0 | 0 | 0 | 0 |
| GHITM | Q9H3K2 | 0 | 0 | 0 | 0 | 0 |
| GID8 | Q9NWU2 | 110363.51 | 0 | 0 | 0 | 0 |
| GIGYF2 | Q6Y7W6-3 | 0 | 0 | 0 | 0 | 0 |
| GIGYF2 | Q6Y7W6-4 | 0 | 69898.82 | 0 | 0 | 0 |
| GIMAP4 | Q9NUV9 | 47516.992 | 0 | 85922.22 | 0 | 80435.6 |
| GINS1 | Q14691 | 0 | 0 | 0 | 0 | 0 |
| GINS2 | Q9Y248 | 0 | 0 | 0 | 0 | 0 |
| GINS3 | Q9BRX5-3 | 0 | 0 | 0 | 0 | 0 |
| GINS4 | Q9BRT9 | 0 | 0 | 0 | 0 | 0 |
| GIPC1 | O14908-2 | 0 | 0 | 0 | 0 | 0 |
| GIT1 | Q9Y2X7-3 | 125639.304 | 36467.61 | 44371.367 | 51083.375 | 66301.016 |
| GIT2 | Q14161-5 | 168204.48 | 0 | 199925.81 | 0 | 159052.8 |
| GIT2 | Q14161-3 | 0 | 57946.895 | 56715.72 | 71797.625 | 69879.93 |
| GLA | P06280 | 0 | 0 | 0 | 0 | 0 |
| GLB1 | P16278-3 | 0 | 597290.4 | 0 | 0 | 0 |
| GLB1 | P16278-2 | 0 | 0 | 0 | 0 | 0 |
| GLCE | O94923 | 0 | 0 | 0 | 0 | 0 |
| GLE1 | Q53GS7-2 | 0 | 0 | 0 | 0 | 0 |
| GLG1 | Q92896-2 | 456194.9 | 535869.82 | 352408.98 | 0 | 398790.455 |
| GLI3 | P10071 | 0 | 0 | 0 | 0 | 0 |
| GLIPR2 | Q9H4G4 | 639277.9 | 0 | 0 | 0 | 0 |
| GLMN | Q92990 | 0 | 0 | 0 | 0 | 0 |
| GLO1 | Q04760 | 484111.25 | 719392.2 | 626048.94 | 1009450.75 | 459533.22 |
| GLO1 | Q04760-2 | 0 | 0 | 0 | 0 | 0 |
| GLOD4 | Q9HC38-2 | 189566.98 | 278911.88 | 414768.44 | 328901.4 | 207459.77 |
| GLRB | P48167-2 | 0 | 0 | 0 | 0 | 0 |
| GLRX | P35754 | 0 | 0 | 0 | 0 | 116386.125 |
| GLRX3 | O76003 | 180222.47 | 162536 | 230309.08 | 464891.38 | 198334.61 |
| GLRX5 | Q86SX6 | 0 | 0 | 0 | 0 | 0 |
| GLS | O94925-3 | 100716.54 | 0 | 0 | 0 | 0 |
| GLT8D1 | Q68CQ7-2 | 0 | 0 | 0 | 0 | 0 |
| GLT8D2 | Q9H1C3 | 0 | 0 | 0 | 0 | 0 |
| GLTP | Q9NZD2 | 0 | 0 | 0 | 0 | 0 |
| GLUD1 | P00367 | 225397.48 | 457405.16 | 240704.44 | 277430.72 | 203109.06 |
| GLUD1 | P00367-3 | 0 | 49551.785 | 0 | 0 | 0 |
| GLUL | P15104 | 0 | 0 | 0 | 0 | 0 |
| GLYR1 | Q49A26-2 | 81762.15 | 249285.78 | 0 | 0 | 71660.164 |

| Gene | ID | s3_32 | s3_33 | s4_41 | s4_42 | s4_43 |
|---|---|---|---|---|---|---|
| GM2A | P17900 | 0 | 0 | 0 | 0 | 0 |
| GMDS | O60547-2 | 155187.8 | 143911.4 | 0 | 0 | 0 |
| GMEB1 | Q9Y692-2 | 0 | 0 | 0 | 0 | 0 |
| GMEB2 | Q9UKD1 | 0 | 0 | 0 | 0 | 0 |
| GMFB | P60983 | 810365.56 | 775707.5 | 744515.6 | 772558.44 | 749688.75 |
| GMFG | O60234 | 0 | 0 | 0 | 0 | 0 |
| GMPPA | Q96IJ6-2 | 0 | 0 | 0 | 0 | 0 |
| GMPPB | Q9Y5P6-2 | 0 | 0 | 0 | 0 | 117024.414 |
| GMPR | P36959 | 0 | 0 | 0 | 0 | 100698.43 |
| GMPR2 | Q9P2T1-2 | 0 | 0 | 0 | 0 | 0 |
| GMPS | P49915 | 260943.23 | 223382.72 | 207187.47 | 270660.75 | 223180.75 |
| GMPS | P49915-2 | 0 | 0 | 0 | 0 | 0 |
| GNA11 | P29992 | 161726.36 | 0 | 122701.945 | 0 | 155323.1 |
| GNA13 | Q14344 | 223314.42 | 0 | 0 | 0 | 0 |
| GNA14 | O95837 | 0 | 0 | 0 | 0 | 0 |
| GNAI1 | P63096 | 338601.34 | 495877.66 | 231444.69 | 277652.4 | 193621.33 |
| GNAI2 | P04899 | 576166.315 | 670152.443 | 586744.391 | 424223.01 | 606221.642 |
| GNAI2 | P04899-4 | 540619.1 | 608916.2 | 477940.47 | 314934.34 | 563856.94 |
| GNAI3 | P08754 | 513290.9 | 606375.1 | 303786.28 | 321479.34 | 281254.5 |
| GNAO1 | P09471-2 | 0 | 340537.28 | 134615.86 | 0 | 124003.78 |
| GNAQ | P50148 | 118279.516 | 0 | 0 | 0 | 113720.45 |
| GNAS | Q5JWF2 | 196838.58 | 0 | 193980.34 | 0 | 232551.67 |
| GNAS | Q5JWF2-2 | 0 | 0 | 0 | 0 | 0 |
| GNAS | P63092-2 | 0 | 0 | 0 | 0 | 0 |
| GNB1 | P62873 | 515299.007 | 1509907.8 | 717132.12 | 616773.83 | 631384.73 |
| GNB2 | P62879 | 927357.093 | 715122.036 | 1058961.96 | 658203.39 | 1374290.42 |
| GNB4 | Q9HAV0 | 498820 | 0 | 564428.9 | 0 | 600736 |
| GNE | Q9Y223-2 | 0 | 0 | 0 | 0 | 0 |
| GNG12 | Q9UBI6 | 0 | 0 | 0 | 0 | 0 |
| GNG2 | P59768 | 0 | 0 | 0 | 0 | 0 |
| GNL1 | P36915 | 53860.426 | 0 | 0 | 0 | 0 |
| GNL1 | P36915-2 | 0 | 0 | 0 | 0 | 0 |
| GNL2 | Q13823 | 0 | 34189.19 | 0 | 0 | 0 |
| GNL3 | Q9BVP2-2 | 77406.07 | 51623.727 | 50696.375 | 0 | 78716.95 |
| GNPAT | O15228-2 | 0 | 0 | 0 | 0 | 0 |
| GNPDA1 | P46926 | 249427.88 | 516481.72 | 254078.83 | 0 | 244825.78 |
| GNPDA1 | P46926-2 | 0 | 0 | 0 | 0 | 0 |
| GNPDA2 | Q8TDQ7-3 | 110239.234 | 421843.5 | 155376.42 | 0 | 127406.625 |
| GNPNAT1 | Q96EK6 | 0 | 0 | 0 | 0 | 0 |
| GNS | P15586 | 0 | 0 | 0 | 0 | 0 |
| GOLGA2 | Q08379-2 | 0 | 0 | 0 | 0 | 0 |
| GOLGA2 | Q08379 | 80407.5 | 112221.58 | 79475.016 | 61235.64 | 69216.17 |
| GOLGA3 | Q08378-2 | 0 | 57567.906 | 0 | 41943.742 | 40440.3 |

| Gene | ID | s3_32 | s3_33 | s4_41 | s4_42 | s4_43 |
|---|---|---|---|---|---|---|
| GOLGA4 | Q13439-3 | 51330.105 | 0 | 0 | 0 | 0 |
| GOLGA5 | Q8TBA6-2 | 0 | 0 | 0 | 0 | 0 |
| GOLGA7 | Q7Z5G4 | 0 | 0 | 0 | 0 | 0 |
| GOLGB1 | Q14789-2 | 46911.8 | 49405.47 | 44967.023 | 36882.836 | 40285.01 |
| GOLIM4 | O00461 | 27467.98 | 42418.727 | 0 | 0 | 0 |
| GOLM1 | Q8NBJ4-2 | 0 | 0 | 0 | 0 | 0 |
| GOLM2 | Q6P4E1-2 | 0 | 0 | 0 | 0 | 0 |
| GOLPH3 | Q9H4A6 | 0 | 0 | 0 | 0 | 0 |
| GOLT1B | Q9Y3E0 | 342051.02 | 103844.35 | 430343.796 | 0 | 183903.62 |
| GOPC | Q9HD26-2 | 0 | 0 | 0 | 0 | 0 |
| GORAB | Q5T7V8-2 | 0 | 0 | 0 | 0 | 0 |
| GORASP1 | Q9BQQ3-3 | 0 | 0 | 0 | 0 | 0 |
| GORASP2 | Q9H8Y8-3 | 89679.71 | 313368.75 | 64640.63 | 67550.49 | 150648.01 |
| GORASP2 | Q9H8Y8-2 | 0 | 32087.535 | 0 | 0 | 0 |
| GOSR1 | O95249-2 | 0 | 0 | 0 | 0 | 0 |
| GOSR2 | O14653-2 | 0 | 0 | 0 | 0 | 0 |
| GOT1 | P17174 | 531469.8 | 749798.44 | 1181302.6 | 1307617.2 | 898329.8 |
| GOT2 | P00505 | 255280.88 | 1089273.34 | 522321.97 | 0 | 266196.28 |
| GPAA1 | O43292-2 | 0 | 0 | 0 | 0 | 0 |
| GPAA1 | O43292 | 0 | 0 | 0 | 0 | 0 |
| GPATCH1 | Q9BRR8 | 0 | 0 | 0 | 0 | 0 |
| GPATCH8 | Q9UKJ3-2 | 0 | 0 | 0 | 0 | 0 |
| GPC1 | P35052 | 0 | 0 | 0 | 0 | 60844.582 |
| GPC3 | P51654-2 | 0 | 0 | 0 | 0 | 0 |
| GPC4 | O75487 | 293740.1 | 809714.6 | 301244.44 | 0 | 210998.14 |
| GPC4 | O75487-2 | 0 | 0 | 0 | 0 | 0 |
| GPC6 | Q9Y625 | 226321.22 | 396739.1 | 0 | 0 | 0 |
| GPCPD1 | Q9NPB8 | 0 | 0 | 0 | 0 | 0 |
| GPD1 | P21695 | 107276.62 | 332170.7 | 299119.66 | 376016.56 | 483909.66 |
| GPD1 | P21695-2 | 0 | 0 | 0 | 0 | 0 |
| GPD1L | Q8N335 | 0 | 0 | 160641.17 | 0 | 263158.84 |
| GPD2 | P43304 | 83990.04 | 0 | 0 | 0 | 0 |
| GPD2 | P43304-2 | 72922.93 | 78826.73 | 0 | 0 | 0 |
| GPHN | Q9NQX3-2 | 0 | 0 | 0 | 0 | 0 |
| GPI | P06744 | 931870.3 | 722653.75 | 1281838.1 | 688509.7 | 1119779.6 |
| GPKOW | Q92917 | 0 | 0 | 0 | 0 | 0 |
| GPM6B | Q13491-2 | 0 | 0 | 0 | 0 | 0 |
| GPN1 | Q9HCN4-5 | 0 | 0 | 0 | 0 | 0 |
| GPNMB | Q14956-2 | 0 | 0 | 0 | 0 | 0 |
| GPR180 | Q86V85 | 0 | 0 | 0 | 0 | 0 |
| GPR89A | B7ZAQ6-2 | 0 | 0 | 0 | 0 | 0 |
| GPS1 | Q13098-5 | 0 | 0 | 0 | 0 | 78190.12 |
| GPS2 | Q13227-2 | 0 | 0 | 0 | 0 | 0 |

| Gene | ID | s3_32 | s3_33 | s4_41 | s4_42 | s4_43 |
|---|---|---|---|---|---|---|
| GPSM1 | Q86YR5-4 | 0 | 0 | 0 | 0 | 0 |
| GPSM1 | Q86YR5 | 0 | 0 | 0 | 0 | 0 |
| GPT | P24298 | 0 | 0 | 0 | 0 | 0 |
| GPT2 | Q8TD30-2 | 0 | 0 | 0 | 41725.24 | 50860.766 |
| GPX1 | P07203 | 178605.42 | 426542.72 | 0 | 0 | 206039.05 |
| GPX3 | P22352 | 0 | 0 | 0 | 0 | 0 |
| GPX4 | P36969-2 | 0 | 175452.34 | 0 | 0 | 0 |
| GPX7 | Q96SL4 | 453062 | 373010.47 | 661308.44 | 630246.7 | 654091.6 |
| GPX8 | Q8TED1 | 66590.29 | 100301.43 | 0 | 0 | 0 |
| GRAMD1A | Q96CP6-2 | 0 | 0 | 0 | 0 | 0 |
| GRB2 | P62993 | 0 | 0 | 0 | 0 | 55940.934 |
| GRHPR | Q9UBQ7 | 504525.2 | 666206.6 | 646634.5 | 693934.8 | 420896.6 |
| GRID1 | Q9ULK0 | 0 | 0 | 0 | 0 | 0 |
| GRIPAP1 | Q4V328 | 29603.678 | 0 | 0 | 0 | 0 |
| GRK2 | P25098 | 0 | 0 | 0 | 0 | 0 |
| GRN | P28799-2 | 0 | 0 | 0 | 0 | 0 |
| GRPEL1 | Q9HAV7 | 0 | 0 | 0 | 0 | 0 |
| GRSF1 | Q12849 | 92654.79 | 0 | 152321.4 | 223299.8 | 119135.02 |
| GRSF1 | Q12849-5 | 0 | 0 | 0 | 0 | 0 |
| GRWD1 | Q9BQ67 | 202830.12 | 0 | 0 | 198902.55 | 143409.92 |
| GSDMA | Q96QA5 | 0 | 0 | 0 | 0 | 0 |
| GSDMD | P57764 | 0 | 0 | 0 | 0 | 0 |
| GSDME | O60443 | 0 | 0 | 0 | 0 | 0 |
| GSK3A | P49840 | 0 | 0 | 0 | 0 | 0 |
| GSK3B | P49841-2 | 0 | 0 | 0 | 0 | 0 |
| GSKIP | Q9P0R6 | 0 | 0 | 0 | 0 | 0 |
| GSN | P06396 | 1441139.332 | 1525445.52 | 1659238.417 | 2111997.48 | 1107833.646 |
| GSPT1 | P15170-3 | 293938.47 | 0 | 314340.62 | 284942.06 | 257816.06 |
| GSPT1 | P15170-2 | 0 | 0 | 0 | 0 | 0 |
| GSPT2 | Q8IYD1 | 0 | 0 | 0 | 0 | 119816.25 |
| GSR | P00390-2 | 216321.2 | 269213.2 | 298616.18 | 348304.8 | 195746.6 |
| GSS | P48637 | 249839.98 | 349368.53 | 364097.4 | 432591.2 | 267777.8 |
| GSS | P48637-2 | 0 | 0 | 0 | 0 | 0 |
| GSTA4 | O15217 | 0 | 0 | 0 | 0 | 0 |
| GSTK1 | Q9Y2Q3-2 | 0 | 0 | 0 | 0 | 0 |
| GSTM1 | P09488 | 614576.1 | 700231.7 | 680563.6 | 379678.16 | 454535.16 |
| GSTM1 | P09488-2 | 0 | 0 | 0 | 0 | 0 |
| GSTM2 | P28161-2 | 780960.9 | 1737549.46 | 941375.75 | 1102885.6 | 1016167.44 |
| GSTM3 | P21266 | 267860.9 | 461049.5 | 339598.72 | 0 | 224043.97 |
| GSTM4 | Q03013-2 | 628816.25 | 700231.7 | 680563.6 | 379678.16 | 451594.7 |
| GSTM5 | P46439 | 864988.9 | 844180.3 | 0 | 0 | 0 |
| GSTO1 | P78417 | 0 | 0 | 0 | 0 | 0 |
| GSTO1 | P78417-3 | 0 | 0 | 0 | 0 | 0 |

| Gene | ID | s3_32 | s3_33 | s4_41 | s4_42 | s4_43 |
| --- | --- | --- | --- | --- | --- | --- |
| GSTP1 | P09211 | 2373803.395 | 5680937.01 | 3381608.477 | 3441723.2 | 2064640.11 |
| GSTT1 | P30711 | 0 | 0 | 0 | 0 | 0 |
| GSTT1 | P30711-2 | 0 | 0 | 0 | 0 | 0 |
| GSTT2 | P0CG29 | 0 | 0 | 0 | 0 | 0 |
| GSTZ1 | O43708-2 | 88031.77 | 0 | 0 | 0 | 0 |
| GTF2A1 | P52655 | 0 | 0 | 0 | 0 | 0 |
| GTF2B | Q00403 | 0 | 0 | 0 | 0 | 180849.66 |
| GTF2E1 | P29083 | 0 | 0 | 0 | 0 | 0 |
| GTF2E2 | P29084 | 0 | 0 | 0 | 0 | 0 |
| GTF2F1 | P35269 | 158742.03 | 135795.89 | 0 | 0 | 0 |
| GTF2F2 | P13984 | 0 | 0 | 0 | 0 | 0 |
| GTF2I | P78347-2 | 198554.73 | 618863.424 | 181580.81 | 0 | 133465.31 |
| GTF3C1 | Q12789-3 | 0 | 0 | 0 | 0 | 0 |
| GTF3C2 | Q8WUA4 | 0 | 0 | 0 | 0 | 0 |
| GTF3C3 | Q9Y5Q9 | 0 | 0 | 0 | 0 | 0 |
| GTF3C4 | Q9UKN8 | 0 | 0 | 0 | 0 | 0 |
| GTF3C5 | Q9Y5Q8-2 | 0 | 0 | 0 | 0 | 0 |
| GTPBP1 | O00178 | 81262.414 | 0 | 43715.266 | 0 | 118505.305 |
| GTPBP10 | A4D1E9-2 | 0 | 0 | 0 | 0 | 0 |
| GTPBP4 | Q9BZE4 | 0 | 50286.84 | 52183.367 | 0 | 62725.75 |
| GTPBP4 | Q9BZE4-2 | 0 | 0 | 0 | 0 | 0 |
| GTPBP6 | O43824 | 0 | 0 | 0 | 0 | 0 |
| GUF1 | Q8N442 | 0 | 0 | 0 | 0 | 0 |
| GUK1 | Q16774-2 | 119717.86 | 198334.44 | 0 | 0 | 120159.17 |
| GULP1 | Q9UBP9-3 | 0 | 0 | 0 | 0 | 0 |
| GULP1 | Q9UBP9-2 | 0 | 0 | 0 | 0 | 0 |
| GUSB | P08236-2 | 0 | 0 | 0 | 0 | 0 |
| GXYLT1 | Q4G148-2 | 0 | 0 | 0 | 0 | 0 |
| GYG1 | P46976-2 | 0 | 0 | 0 | 0 | 757143.44 |
| GYG2 | O15488-2 | 0 | 40874.65 | 0 | 0 | 0 |
| GYPA | P02724-2 | 0 | 0 | 0 | 0 | 0 |
| GYPC | P04921-2 | 132758.52 | 0 | 146446.25 | 0 | 103879.414 |
| GYS1 | P13807 | 480833.41 | 0 | 521534.395 | 734849.26 | 621282.026 |
| H1-0 | P07305 | 0 | 1261550.9 | 0 | 0 | 0 |
| H1-0 | P07305-2 | 0 | 0 | 0 | 0 | 0 |
| H1-1 | Q02539 | 0 | 2996787.2 | 0 | 0 | 0 |
| H1-10 | Q92522 | 514652.12 | 1085836.1 | 722730.7 | 571550.25 | 618788.44 |
| H1-2 | P16403 | 0 | 209541.84 | 0 | 0 | 0 |
| H1-3 | P16402 | 0 | 307404.47 | 0 | 0 | 0 |
| H1-4 | P10412 | 0 | 206840.94 | 0 | 0 | 54089.434 |
| H1-5 | P16401 | 0 | 0 | 0 | 0 | 37498.08 |
| H1-6 | P22492 | 0 | 0 | 0 | 0 | 0 |
| H2AC20 | Q16777 | 40001027.44 | 144494796.9 | 111213065.9 | 49212361.78 | 43387445.88 |

| Gene | ID | s3_32 | s3_33 | s4_41 | s4_42 | s4_43 |
|---|---|---|---|---|---|---|
| H2AC21 | Q8IUE6 | 49833175.44 | 137381817.1 | 76283127.8 | 34829775.75 | 61424387.47 |
| H2AC4 | P04908 | 40001027.44 | 144494796.9 | 111213065.9 | 49212361.78 | 42926313.88 |
| H2AX | P16104 | 46644500.6 | 130492115.5 | 76543010.96 | 34944168.41 | 56436422.23 |
| H2AZ1 | P0C0S5 | 56280.305 | 1189518.6 | 99609.27 | 0 | 68572.33 |
| H2BC12 | O60814 | 8042898.5 | 38470758.72 | 4611382.77 | 6560401.73 | 9930671.36 |
| H2BC20P | Q6DN03 | 0 | 0 | 158398.38 | 0 | 126323.21 |
| H2BC5 | P58876 | 63535.844 | 80318.73 | 131705.69 | 110954.29 | 0 |
| H3-3A | P84243 | 575516.75 | 489809.56 | 0 | 0 | 1023803.94 |
| H3C1 | P68431 | 956544.25 | 811236.045 | 719920.58 | 162167.5 | 1473612.71 |
| H3C15 | Q71DI3 | 430144 | 248257.286 | 429783.984 | 68811.016 | 852511.3 |
| H4C1 | P62805 | 544673.15 | 6662640.2 | 1091120.646 | 679988.3 | 1261070.43 |
| H6PD | O95479-2 | 105195.86 | 0 | 0 | 0 | 80805.18 |
| HAAO | P46952 | 0 | 0 | 0 | 0 | 73600.516 |
| HACD1 | B0YJ81 | 0 | 0 | 0 | 0 | 0 |
| HACD2 | Q6Y1H2 | 0 | 0 | 0 | 0 | 0 |
| HACD3 | Q9P035 | 617967.65 | 191268.92 | 425547.875 | 60796.785 | 83444 |
| HADH | Q16836-2 | 466084.75 | 1684064.8 | 816069.3 | 981317.1 | 786170.06 |
| HADHA | P40939 | 1319981.653 | 1655276.191 | 1539193.11 | 1671498.75 | 1038954.24 |
| HADHB | P55084-2 | 518467.66 | 1040947.8 | 798509.34 | 597395 | 398915.25 |
| HAGH | Q16775-2 | 0 | 0 | 181744.83 | 0 | 109026.19 |
| HAL | P42357-2 | 0 | 0 | 0 | 0 | 0 |
| HAPLN1 | P10915 | 106020.25 | 5548135.32 | 0 | 0 | 0 |
| HAPLN3 | Q96S86 | 0 | 96002.69 | 0 | 0 | 0 |
| HARS | P12081 | 526309.5 | 34181.094 | 533843.94 | 345076.75 | 410406.28 |
| HARS2 | P49590-2 | 175204.62 | 0 | 151252.11 | 0 | 176822.7 |
| HAT1 | O14929 | 150851.88 | 0 | 0 | 0 | 0 |
| HAT1 | O14929-2 | 0 | 0 | 0 | 0 | 0 |
| HAUS1 | Q96CS2 | 0 | 0 | 0 | 0 | 0 |
| HAUS3 | Q68CZ6 | 0 | 17433.918 | 0 | 0 | 0 |
| HAUS4 | Q9H6D7-2 | 0 | 0 | 0 | 0 | 0 |
| HAUS6 | Q7Z4H7-2 | 0 | 0 | 0 | 0 | 0 |
| HBA1 | P69905 | 20158055.42 | 38074933.37 | 16501230.62 | 18972568.25 | 22919611.38 |
| HBB | P68871 | 6203450.33 | 22353589.38 | 3586749 | 3292877.066 | 2617343.61 |
| HBD | P02042 | 2763772.91 | 15285711.88 | 1680253.5 | 1543285.5 | 682505.94 |
| HBE1 | P02100 | 670808.075 | 14805724 | 0 | 0 | 0 |
| HBG1 | P69891 | 46067044.69 | 84996779.11 | 30289923.42 | 24512854.99 | 26831870.16 |
| HBG2 | P69892 | 49770096.69 | 85202975.91 | 31192533.35 | 25967668.1 | 28826291.84 |
| HBM | Q6B0K9 | 0 | 348780.9 | 0 | 0 | 0 |
| HBQ1 | P09105 | 0 | 0 | 0 | 0 | 0 |
| HBS1L | Q9Y450-4 | 0 | 0 | 0 | 0 | 0 |
| HBZ | P02008 | 27882.46 | 3090158.297 | 0 | 0 | 0 |
| HCCS | P53701 | 0 | 0 | 0 | 0 | 0 |
| HCFC1 | P51610 | 65758.71 | 538899.49 | 85471.23 | 70400.06 | 64966.285 |

| Gene | ID | s3_32 | s3_33 | s4_41 | s4_42 | s4_43 |
|---|---|---|---|---|---|---|
| HCFC1 | P51610-2 | 0 | 0 | 0 | 0 | 0 |
| HCFC2 | Q9Y5Z7 | 0 | 0 | 2436018.2 | 5728076 | 0 |
| HCLS1 | P14317 | 0 | 0 | 0 | 0 | 0 |
| HDAC1 | Q13547 | 0 | 45189.008 | 26490.824 | 0 | 0 |
| HDAC2 | Q92769 | 247718.13 | 458380.27 | 34511.973 | 0 | 0 |
| HDAC2 | Q92769-3 | 0 | 0 | 0 | 0 | 0 |
| HDAC4 | P56524 | 0 | 0 | 0 | 0 | 0 |
| HDAC6 | Q9UBN7 | 94746.195 | 0 | 55168.418 | 0 | 111417.36 |
| HDAC6 | Q9UBN7-2 | 0 | 0 | 0 | 0 | 0 |
| HDAC8 | Q9BY41 | 0 | 0 | 0 | 0 | 0 |
| HDDC2 | Q7Z4H3-2 | 0 | 0 | 0 | 0 | 0 |
| HDGF | P51858 | 455486.34 | 1633328.9 | 639610.9 | 1529531.4 | 612211.1 |
| HDGF | P51858-2 | 0 | 0 | 0 | 0 | 0 |
| HDGFL2 | Q7Z4V5-2 | 755864.5 | 757250.5 | 921915.7 | 787557.1 | 726092.9 |
| HDGFL2 | Q7Z4V5-3 | 755864.5 | 757250.5 | 921915.7 | 787557.1 | 726092.9 |
| HDGFL3 | Q9Y3E1 | 925721.25 | 290141.38 | 919054.6 | 781203.2 | 723517 |
| HDHD2 | Q9H0R4 | 119216.19 | 0 | 153561.66 | 0 | 153648.86 |
| HDHD5 | Q9BXW7-2 | 208839.27 | 0 | 177902.58 | 0 | 178159.95 |
| HDLBP | Q00341 | 903993.49 | 931404.46 | 798317.91 | 599561.96 | 820072.314 |
| HEATR1 | Q9H583 | 52329.406 | 15805.533 | 0 | 0 | 0 |
| HEATR5A | Q86XA9-2 | 0 | 0 | 0 | 0 | 0 |
| HEBP1 | Q9NRV9 | 84102.94 | 0 | 103642.61 | 0 | 90505.11 |
| HEBP2 | Q9Y5Z4 | 0 | 0 | 0 | 296131.56 | 38936.95 |
| HECTD1 | Q9ULT8 | 0 | 24140.297 | 0 | 0 | 0 |
| HELLS | Q9NRZ9-2 | 0 | 0 | 0 | 0 | 0 |
| HELZ | P42694-2 | 0 | 34413.215 | 0 | 0 | 0 |
| HEPHL1 | Q6MZM0 | 0 | 0 | 0 | 0 | 0 |
| HERC4 | Q5GLZ8-2 | 0 | 0 | 0 | 0 | 0 |
| HEXA | P06865 | 0 | 0 | 0 | 0 | 0 |
| HEXB | P07686 | 0 | 197183.77 | 0 | 0 | 0 |
| HEXIM1 | O94992 | 0 | 0 | 0 | 0 | 0 |
| HGH1 | Q9BTY7 | 0 | 0 | 0 | 0 | 0 |
| HGS | O14964-2 | 0 | 0 | 0 | 0 | 0 |
| HGS | O14964 | 0 | 0 | 0 | 0 | 0 |
| HHATL | Q9HCP6 | 0 | 0 | 0 | 0 | 0 |
| HIBADH | P31937 | 167544.7 | 154498 | 272292.47 | 417479.5 | 227472.81 |
| HIBCH | Q6NVY1 | 0 | 0 | 0 | 0 | 0 |
| HIBCH | Q6NVY1-2 | 0 | 0 | 0 | 0 | 0 |
| HIC1 | Q14526-2 | 50842.14 | 53287.02 | 0 | 0 | 0 |
| HIF1AN | Q9NWT6 | 0 | 0 | 0 | 0 | 0 |
| HIGD1A | Q9Y241 | 0 | 28235.01 | 0 | 0 | 0 |
| HIGD2A | Q9BW72 | 0 | 0 | 0 | 0 | 0 |
| HIKESHI | Q53FT3 | 0 | 0 | 0 | 0 | 0 |

| Gene | ID | s3_32 | s3_33 | s4_41 | s4_42 | s4_43 |
|---|---|---|---|---|---|---|
| HINT1 | P49773 | 291897.4 | 559110.44 | 462233.7 | 1431740.6 | 378426.7 |
| HINT2 | Q9BX68 | 204694.55 | 0 | 0 | 0 | 159656.78 |
| HINT3 | Q9NQE9 | 0 | 0 | 0 | 0 | 0 |
| HIP1 | O00291-3 | 88373.945 | 0 | 68575.83 | 0 | 0 |
| HK1 | P19367 | 257270.35 | 330231.06 | 85491.91 | 73380.445 | 171042.714 |
| HK2 | P52789 | 0 | 0 | 0 | 0 | 0 |
| HLA-A | P04439-2 | 0 | 0 | 0 | 0 | 0 |
| HLA-B | P01889 | 0 | 0 | 0 | 0 | 0 |
| HLA-DRA | P01903 | 0 | 0 | 0 | 0 | 0 |
| HM13 | Q8TCT9-5 | 41162.152 | 37383.39 | 40280.11 | 0 | 0 |
| HMBOX1 | Q6NT76-2 | 0 | 0 | 0 | 0 | 0 |
| HMBS | P08397-2 | 65950.86 | 0 | 88820 | 0 | 88245.305 |
| HMCN1 | Q96RW7-2 | 0 | 0 | 0 | 0 | 0 |
| HMCN2 | Q8NDA2-2 | 0 | 0 | 0 | 0 | 0 |
| HMCN2 | Q8NDA2 | 0 | 0 | 0 | 0 | 0 |
| HMG20A | Q9NP66 | 0 | 0 | 0 | 0 | 0 |
| HMG20B | Q9P0W2-2 | 0 | 0 | 0 | 0 | 0 |
| HMGA1 | P17096-3 | 0 | 0 | 0 | 0 | 0 |
| HMGA1 | P17096-2 | 0 | 0 | 0 | 0 | 0 |
| HMGA2 | P52926 | 0 | 0 | 0 | 0 | 0 |
| HMGA2 | P52926-2 | 0 | 0 | 0 | 0 | 0 |
| HMGB1 | P09429 | 110587.67 | 668769.06 | 89590.76 | 141893.88 | 159888.08 |
| HMGB2 | P26583 | 0 | 0 | 0 | 0 | 0 |
| HMGB3 | O15347 | 0 | 0 | 0 | 0 | 0 |
| HMGCL | P35914 | 142207.81 | 170609.95 | 208440.12 | 0 | 151622.56 |
| HMGCS1 | Q01581 | 0 | 0 | 0 | 0 | 0 |
| HMGCS2 | P54868-2 | 0 | 0 | 0 | 0 | 0 |
| HMGN1 | P05114 | 0 | 0 | 0 | 0 | 0 |
| HMGN3 | Q15651 | 0 | 0 | 0 | 0 | 0 |
| HMGN5 | P82970 | 0 | 0 | 0 | 0 | 0 |
| HMGXB4 | Q9UGU5 | 0 | 0 | 0 | 0 | 0 |
| HMOX1 | P09601 | 0 | 0 | 0 | 0 | 0 |
| HMOX2 | P30519 | 119078.11 | 74380.754 | 124533.84 | 0 | 111787.09 |
| HNMT | P50135 | 0 | 0 | 0 | 0 | 0 |
| HNRNPA0 | Q13151 | 1851886.916 | 6543585.786 | 1342993.66 | 1298956 | 1091518.164 |
| HNRNPA1 | P09651 | 4188272.8 | 9177839 | 3970463.8 | 4658179 | 2873148 |
| HNRNPA1 | P09651-2 | 4343334.032 | 9473387.74 | 4153031.373 | 4814130.125 | 2942523.13 |
| HNRNPA2B1 | P22626 | 5652736.314 | 11821911.13 | 7855460.56 | 6288477.73 | 6389574.11 |
| HNRNPA3 | P51991 | 3000754.066 | 4839623.54 | 2622369.59 | 3465161.464 | 1938808.116 |
| HNRNPA3 | P51991-2 | 2912362.6 | 4692207.2 | 2565977.41 | 3463547.29 | 1937043.2 |
| HNRNPAB | Q99729-2 | 1161760.1 | 628413.2 | 1303467.9 | 1530819.6 | 724985.94 |
| HNRNPC | P07910 | 2209189.966 | 8118096.06 | 1708377.61 | 2284381.4 | 1278363.13 |
| HNRNPC | P07910-2 | 2420586.195 | 5458474.78 | 1897603.59 | 2139361.65 | 1416375.684 |

| Gene | ID | s3_32 | s3_33 | s4_41 | s4_42 | s4_43 |
| --- | --- | ---: | ---: | ---: | ---: | ---: |
| HNRNPCL1 | O60812 | 0 | 5481899.5 | 0 | 0 | 0 |
| HNRNPD | Q14103-3 | 2148695.5 | 1362273.31 | 2159280 | 4086966 | 1360035.5 |
| HNRNPDL | O14979-2 | 620453.9 | 544021.94 | 597929 | 457143.53 | 474989.62 |
| HNRNPDL | O14979 | 0 | 91907.08 | 0 | 0 | 271592.3 |
| HNRNPF | P52597 | 1928654.537 | 2276967.203 | 1513445.74 | 1613767.38 | 1195817.62 |
| HNRNPH1 | P31943 | 2223050.05 | 3722230.85 | 1670326.99 | 1927471.685 | 1299186.01 |
| HNRNPH2 | P55795 | 1955135.71 | 3806853.3 | 1818716.34 | 1686965.63 | 1235067.99 |
| HNRNPH3 | P31942 | 858281.88 | 1376621.58 | 851742.04 | 831066.73 | 530787.79 |
| HNRNPH3 | P31942-2 | 0 | 19145.887 | 26731.559 | 0 | 0 |
| HNRNPK | P61978-2 | 6487270.46 | 9932002.36 | 5570538.104 | 4094359.328 | 4728985.92 |
| HNRNPK | P61978-3 | 6413372.44 | 10513418.39 | 5617358.984 | 4436989.238 | 4449178.7 |
| HNRNPL | P14866 | 734559.8 | 2141859 | 572033 | 583249.44 | 456829.6 |
| HNRNPLL | Q8WVV9-4 | 98711.67 | 0 | 0 | 0 | 87639.36 |
| HNRNPM | P52272 | 2332491.28 | 4123446.4 | 1496656.33 | 1513216.9 | 1315812.98 |
| HNRNPM | P52272-2 | 41261.523 | 53153.504 | 54735.258 | 60922.992 | 0 |
| HNRNPR | O43390 | 645042.35 | 2031925.28 | 817428.42 | 702346.955 | 478156.026 |
| HNRNPR | O43390-2 | 622816.164 | 1836182.9 | 843336.2 | 683433.74 | 492424.81 |
| HNRNPU | Q00839-2 | 4184914.73 | 5501148.03 | 3693461.23 | 2700550.5 | 3133381 |
| HNRNPU | Q00839 | 261336.83 | 351603.56 | 254060.8 | 223079.17 | 0 |
| HNRNPUL1 | Q9BUJ2-2 | 331172.92 | 570929.13 | 340984.97 | 189203.96 | 532418.216 |
| HNRNPUL2 | Q1KMD3 | 621018.756 | 620779.86 | 512478.08 | 137676.06 | 535009.08 |
| HOMER1 | Q86YM7-2 | 0 | 0 | 0 | 0 | 0 |
| HOMER3 | Q9NSC5-2 | 0 | 0 | 149280.6 | 0 | 0 |
| HOOK3 | Q86VS8 | 102913.445 | 0 | 0 | 0 | 13390.318 |
| HOXA10 | P31260 | 0 | 0 | 0 | 0 | 0 |
| HOXA11 | P31270 | 0 | 0 | 0 | 0 | 0 |
| HOXA13 | P31271 | 0 | 0 | 0 | 0 | 0 |
| HOXC11 | O43248 | 0 | 0 | 0 | 0 | 0 |
| HOXD12 | P35452 | 0 | 0 | 0 | 0 | 0 |
| HOXD13 | P35453 | 0 | 0 | 0 | 0 | 0 |
| HOXD9 | P28356 | 0 | 0 | 0 | 0 | 0 |
| HP | P00738 | 0 | 0 | 0 | 0 | 0 |
| HP1BP3 | Q5SSJ5 | 0 | 674731.06 | 367788.7 | 0 | 367606.03 |
| HPF1 | Q9NWY4 | 0 | 0 | 0 | 0 | 0 |
| HPGDS | O60760 | 0 | 0 | 0 | 0 | 0 |
| HPR | P00739-2 | 0 | 0 | 0 | 0 | 0 |
| HPRT1 | P00492 | 214962.27 | 0 | 167584.44 | 0 | 173815.64 |
| HPSE2 | Q8WWQ2-3 | 0 | 0 | 0 | 0 | 0 |
| HPX | P02790 | 441962.9 | 0 | 328023.97 | 0 | 175286.48 |
| HRC | P23327 | 128943.51 | 221737.9 | 288079.66 | 252178.45 | 180389.27 |
| HRG | P04196 | 0 | 0 | 0 | 0 | 0 |
| HRH2 | P25021-2 | 0 | 0 | 0 | 0 | 0 |
| HRNR | Q86YZ3 | 0 | 0 | 0 | 0 | 0 |

| Gene | ID | s3_32 | s3_33 | s4_41 | s4_42 | s4_43 |
|---|---|---|---|---|---|---|
| HS1BP3 | Q53T59 | 0 | 0 | 0 | 0 | 0 |
| HS2ST1 | Q7LGA3 | 0 | 0 | 0 | 0 | 0 |
| HSBP1 | O75506 | 0 | 38456.477 | 0 | 0 | 0 |
| HSD17B10 | Q99714 | 1047978.9 | 1054595.81 | 1232845.7 | 753029.6 | 802301.35 |
| HSD17B11 | Q8NBQ5 | 0 | 0 | 0 | 0 | 0 |
| HSD17B12 | Q53GQ0 | 248905.57 | 370018.712 | 198870.86 | 0 | 135769.55 |
| HSD17B4 | P51659 | 276440.9 | 628232.695 | 192585.34 | 0 | 185426.23 |
| HSD17B8 | Q92506 | 0 | 0 | 0 | 0 | 0 |
| HSD3B1 | P14060 | 0 | 0 | 0 | 0 | 0 |
| HSDL1 | Q3SXM5 | 0 | 0 | 0 | 0 | 0 |
| HSDL2 | Q6YN16 | 381161.44 | 489709.78 | 533862.94 | 822800.56 | 543573.1 |
| HSDL2 | Q6YN16-2 | 0 | 0 | 0 | 0 | 0 |
| HSF1 | Q00613-2 | 0 | 0 | 0 | 0 | 0 |
| HSP90AA1 | P07900-2 | 1579046.21 | 3208632.036 | 1789151.63 | 1461915.69 | 1441418.045 |
| HSP90AA4P | Q58FG1 | 1104357.9 | 1762497.6 | 1333819 | 791365.44 | 1626011.9 |
| HSP90AB1 | P08238 | 2247166.12 | 5611067.394 | 2879926.68 | 2288931.49 | 1997504.14 |
| HSP90AB3P | Q58FF7 | 1895885.9 | 4318868.5 | 2306742.8 | 1619897.1 | 2231879.2 |
| HSP90AB4P | Q58FF6 | 489211.5 | 2104170 | 884667.9 | 487195.12 | 1302030.6 |
| HSP90B1 | P14625 | 2523129 | 6486901.6 | 2909919.31 | 2540845.2 | 3364152.605 |
| HSPA12A | O43301 | 0 | 0 | 0 | 0 | 0 |
| HSPA12B | Q96MM6 | 153048.524 | 289988.86 | 139093.879 | 52503.4 | 96678.05 |
| HSPA13 | P48723 | 0 | 0 | 0 | 0 | 139666.34 |
| HSPA14 | Q0VDF9 | 0 | 0 | 114062.84 | 0 | 104067.336 |
| HSPA1A | P0DMV8 | 1393106.11 | 1944171.284 | 1643312.08 | 1824627.597 | 1496482.83 |
| HSPA2 | P54652 | 547421.05 | 2345371.16 | 383049.966 | 1022620.27 | 274459.7 |
| HSPA4 | P34932 | 445459.72 | 731218.185 | 477359 | 772319 | 518972.9 |
| HSPA4L | O95757 | 247526.02 | 507533 | 289627.78 | 603381.1 | 182889.89 |
| HSPA5 | P11021 | 1530214.81 | 7804322 | 1281233.3 | 2609284.01 | 840607.82 |
| HSPA6 | P17066 | 207563.17 | 1772661.2 | 146492.926 | 657279.5 | 157002.62 |
| HSPA8 | P11142 | 2388992.685 | 5840794.796 | 2321072.32 | 3439703.296 | 1713374.73 |
| HSPA9 | P38646 | 385128.94 | 997518.81 | 364473.85 | 556999.43 | 290281.01 |
| HSPB1 | P04792 | 6133226.4 | 5524658.22 | 9755438.36 | 12093791.7 | 7201638.3 |
| HSPB11 | Q9Y547 | 178839.05 | 330784.94 | 0 | 0 | 106379.88 |
| HSPB2 | Q16082 | 2310628.2 | 41962.05 | 4373850.56 | 4341202.04 | 4496253.84 |
| HSPB3 | Q12988 | 127916.805 | 0 | 345449.56 | 123757.02 | 207150.22 |
| HSPB6 | O14558 | 1877331.116 | 447102.606 | 8872957.616 | 10241524.22 | 8878966.08 |
| HSPB7 | Q9UBY9 | 784562.15 | 0 | 1310080.288 | 1741543.19 | 1428146.07 |
| HSPB7 | Q9UBY9-2 | 0 | 0 | 52011.234 | 55672.586 | 0 |
| HSPB8 | Q9UJY1 | 0 | 0 | 0 | 0 | 0 |
| HSPBP1 | Q9NZL4 | 137070.38 | 0 | 0 | 0 | 154839.25 |
| HSPD1 | P10809 | 2125951.38 | 2796243.89 | 1781992.71 | 2051755.376 | 1160187.784 |
| HSPE1 | P61604 | 278882.44 | 887989.6 | 376076.34 | 638793.9 | 178792.3 |
| HSPG2 | P98160 | 710639.86 | 851462.78 | 758569.04 | 1056345.9 | 822505.82 |

| Gene | ID | s3_32 | s3_33 | s4_41 | s4_42 | s4_43 |
|---|---|---|---|---|---|---|
| HSPH1 | Q92598-2 | 209174 | 603386.94 | 335539.75 | 0 | 208245.62 |
| HTATSF1 | O43719 | 0 | 0 | 0 | 0 | 115984.65 |
| HTD2 | P86397 | 0 | 0 | 0 | 0 | 0 |
| HTR5A | P47898 | 0 | 0 | 0 | 0 | 0 |
| HTRA2 | O43464-2 | 0 | 0 | 0 | 0 | 0 |
| HTT | P42858 | 123133.89 | 0 | 0 | 0 | 0 |
| HUS1 | O60921-2 | 0 | 0 | 0 | 0 | 0 |
| HUWE1 | Q7Z6Z7-2 | 216271.544 | 33388.848 | 247164.238 | 0 | 177167.98 |
| HYI | Q5T013-3 | 0 | 0 | 0 | 0 | 0 |
| HYOU1 | Q9Y4L1 | 754101.2 | 1010227.99 | 641479.25 | 645080.8 | 542299.4 |
| HYPK | Q9NX55 | 0 | 0 | 0 | 0 | 0 |
| IAH1 | Q2TAA2-2 | 0 | 0 | 0 | 0 | 0 |
| IARS1 | P41252 | 510535.885 | 344931.09 | 490435.947 | 232536.3 | 354222.66 |
| IARS2 | Q9NSE4 | 0 | 0 | 0 | 0 | 0 |
| IBA57 | Q5T440 | 0 | 0 | 0 | 0 | 0 |
| ICMT | O60725 | 0 | 0 | 0 | 0 | 0 |
| ID1 | P41134-2 | 0 | 0 | 0 | 0 | 0 |
| IDE | P14735 | 0 | 0 | 0 | 0 | 0 |
| IDH1 | O75874 | 366186.75 | 376409.16 | 474706.97 | 526949.8 | 397202 |
| IDH2 | P48735 | 1466754.54 | 3124081.49 | 2019481.705 | 1964508.864 | 1209040.75 |
| IDH3A | P50213-2 | 339032.56 | 0 | 0 | 573497.9 | 360599.7 |
| IDH3B | O43837-2 | 0 | 0 | 0 | 0 | 0 |
| IDH3G | P51553 | 96469.63 | 0 | 125316.17 | 210569.47 | 95335.13 |
| IDI1 | Q13907-2 | 162184.4 | 0 | 168876.06 | 0 | 158572.73 |
| IDI2 | Q9BXS1 | 0 | 0 | 0 | 0 | 0 |
| IDUA | P35475-2 | 0 | 0 | 0 | 0 | 0 |
| IER3IP1 | Q9Y5U9 | 0 | 0 | 0 | 0 | 0 |
| IFI16 | Q16666-2 | 0 | 0 | 0 | 0 | 0 |
| IFIT1 | P09914-2 | 0 | 0 | 0 | 0 | 0 |
| IFIT5 | Q13325 | 90667.41 | 0 | 0 | 0 | 86663.09 |
| IFITM1 | P13164 | 0 | 0 | 0 | 0 | 0 |
| IFT122 | Q9HBG6-3 | 0 | 0 | 0 | 0 | 0 |
| IFT122 | Q9HBG6-10 | 0 | 0 | 0 | 0 | 0 |
| IFT20 | Q8IY31-2 | 0 | 0 | 0 | 0 | 0 |
| IFT22 | Q9H7X7-2 | 0 | 0 | 0 | 0 | 0 |
| IFT27 | Q9BW83-2 | 130656.27 | 0 | 255391.86 | 0 | 270827.44 |
| IFT57 | Q9NWB7 | 0 | 0 | 0 | 0 | 0 |
| IGBP1 | P78318 | 0 | 0 | 0 | 0 | 0 |
| IGDCC4 | Q8TDY8 | 0 | 0 | 0 | 0 | 0 |
| IGDCC4 | Q8TDY8-2 | 0 | 0 | 0 | 0 | 0 |
| IGF1R | P08069 | 0 | 0 | 0 | 0 | 0 |
| IGF2BP1 | Q9NZI8 | 435668.06 | 3978120.24 | 316559 | 0 | 490076.62 |
| IGF2BP2 | Q9Y6M1-1 | 510452.4 | 1717212.375 | 301131.28 | 295053 | 409580.34 |

| Gene | ID | s3_32 | s3_33 | s4_41 | s4_42 | s4_43 |
|---|---|---|---|---|---|---|
| IGF2BP3 | O00425 | 800414.2 | 1011269.884 | 636554.8 | 632876.1 | 1016003.3 |
| IGF2R | P11717 | 301229.265 | 192477.332 | 298700.012 | 0 | 282140.6 |
| IGFN1 | Q86VF2-5 | 0 | 0 | 0 | 0 | 0 |
| IGHA1 | P01876 | 0 | 0 | 0 | 0 | 0 |
| IGHA2 | P01877 | 0 | 0 | 0 | 0 | 0 |
| IGHG1 | P01857 | 1392264.8 | 544651 | 3210308.076 | 3619585.306 | 3811100.34 |
| IGHG2 | P01859 | 463096.62 | 0 | 1133683.2 | 3833300.2 | 1073215.8 |
| IGHG3 | P01860 | 285071.38 | 0 | 544806.4 | 1284275.1 | 936748.9 |
| IGHG4 | P01861 | 74876.78 | 183081.27 | 300663.747 | 758763.57 | 841565 |
| IGHM | P01871 | 0 | 0 | 0 | 0 | 0 |
| IGHM | P01871-2 | 0 | 0 | 0 | 0 | 0 |
| IGHV1-18 | A0A0C4DH31 | 0 | 0 | 0 | 0 | 0 |
| IGHV1-24 | A0A0C4DH33 | 0 | 0 | 0 | 0 | 0 |
| IGHV1-46 | P01743 | 0 | 0 | 0 | 0 | 0 |
| IGHV1-69D | A0A0B4J2H0 | 0 | 0 | 0 | 0 | 0 |
| IGHV2-70D | A0A0C4DH43 | 0 | 0 | 0 | 0 | 0 |
| IGHV3-23 | P01764 | 0 | 0 | 0 | 0 | 0 |
| IGHV3-7 | P01780 | 0 | 0 | 0 | 0 | 0 |
| IGHV3-9 | P01782 | 0 | 0 | 0 | 0 | 0 |
| IGHV4-4 | A0A075B6R2 | 0 | 0 | 0 | 0 | 0 |
| IGHV4-61 | A0A0C4DH41 | 0 | 0 | 0 | 0 | 0 |
| IGHV5-10-1 | A0A0J9YXX1 | 0 | 0 | 0 | 0 | 0 |
| IGHV5-51 | A0A0C4DH38 | 0 | 0 | 0 | 0 | 0 |
| IGHV6-1 | A0A0B4J1U7 | 0 | 0 | 0 | 0 | 0 |
| IGKC | P01834 | 1047607.2 | 967169.5 | 2313602.39 | 4050761.72 | 2406915.8 |
| IGKV1-27 | A0A075B6S5 | 0 | 0 | 0 | 0 | 0 |
| IGKV1-39 | P01597 | 0 | 0 | 0 | 0 | 0 |
| IGKV1-6 | A0A0C4DH72 | 0 | 0 | 0 | 0 | 0 |
| IGKV1D-13 | A0A0B4J2D9 | 0 | 0 | 0 | 0 | 0 |
| IGKV1D-33 | P01593 | 0 | 0 | 0 | 0 | 0 |
| IGKV2-40 | A0A087WW87 | 0 | 0 | 0 | 0 | 0 |
| IGKV2D-24 | A0A075B6R9 | 0 | 0 | 0 | 0 | 0 |
| IGKV3-20 | P01619 | 0 | 0 | 0 | 0 | 0 |
| IGKV3-7 | A0A075B6H7 | 0 | 0 | 0 | 0 | 0 |
| IGKV3D-11 | A0A0A0MRZ8 | 0 | 0 | 0 | 0 | 0 |
| IGKV3D-20 | A0A0C4DH25 | 0 | 0 | 0 | 0 | 0 |
| IGKV4-1 | P06312 | 0 | 0 | 0 | 0 | 0 |
| IGLC2 | P0DOY2 | 0 | 0 | 0 | 0 | 184582.16 |
| IGLC6 | P0CF74 | 0 | 0 | 0 | 0 | 0 |
| IGLL5 | B9A064 | 0 | 0 | 0 | 0 | 163405.38 |
| IGLON5 | A6NGN9 | 0 | 0 | 0 | 0 | 0 |
| IGLV1-40 | P01703 | 0 | 0 | 0 | 0 | 0 |
| IGLV1-47 | P01700 | 0 | 0 | 0 | 0 | 0 |

| Gene | ID | s3_32 | s3_33 | s4_41 | s4_42 | s4_43 |
| --- | --- | --- | --- | --- | --- | --- |
| IGLV2-11 | P01706 | 0 | 0 | 0 | 0 | 0 |
| IGLV3-19 | P01714 | 0 | 0 | 0 | 0 | 0 |
| IGLV3-9 | A0A075B6K5 | 0 | 0 | 0 | 0 | 0 |
| IGLV6-57 | P01721 | 0 | 0 | 0 | 0 | 0 |
| IGSF1 | Q8N6C5-2 | 0 | 0 | 0 | 0 | 0 |
| IGSF22 | Q8N9C0-2 | 0 | 0 | 0 | 0 | 0 |
| IGSF3 | O75054-2 | 0 | 22353.883 | 0 | 0 | 0 |
| IGSF8 | Q969P0-3 | 0 | 0 | 0 | 0 | 0 |
| IGSF8 | Q969P0-2 | 0 | 0 | 0 | 0 | 0 |
| IK | Q13123 | 163281.17 | 35659.496 | 221415.647 | 54282.598 | 175451.76 |
| IKBIP | Q70UQ0-4 | 0 | 0 | 0 | 0 | 0 |
| IKBIP | Q70UQ0-2 | 0 | 0 | 0 | 0 | 0 |
| IKBKG | Q9Y6K9-2 | 0 | 0 | 0 | 0 | 0 |
| IL17B | Q9UHF5 | 0 | 0 | 0 | 0 | 0 |
| IL1RN | P18510-2 | 0 | 0 | 0 | 0 | 0 |
| IL6ST | P40189-3 | 0 | 0 | 0 | 0 | 0 |
| ILF2 | Q12905 | 685156.5 | 1152052.853 | 631562.34 | 513110.475 | 507309.38 |
| ILF3 | Q12906 | 1176451.8 | 1938041.97 | 1046657.505 | 783617.8 | 1108446.755 |
| ILF3 | Q12906-7 | 0 | 150741.97 | 99462.305 | 70484.05 | 65429.695 |
| ILK | Q13418-2 | 0 | 284564.56 | 0 | 0 | 0 |
| ILKAP | Q9H0C8 | 0 | 0 | 0 | 0 | 0 |
| ILVBL | A1L0T0 | 137805.307 | 62648.786 | 117261.21 | 86962.393 | 73267.16 |
| IMMT | Q16891-2 | 310400.509 | 261945.216 | 297171.276 | 259352.32 | 242604.6 |
| IMMT | Q16891-3 | 283632.16 | 232166.12 | 252531.53 | 225853.75 | 242604.6 |
| IMMT | Q16891 | 32218.98 | 29779.098 | 44639.75 | 37509.586 | 0 |
| IMP3 | Q9NV31 | 0 | 0 | 0 | 0 | 0 |
| IMP4 | Q96G21 | 0 | 0 | 0 | 0 | 0 |
| IMPA1 | P29218-3 | 0 | 0 | 0 | 0 | 181059.53 |
| IMPA2 | O14732-2 | 0 | 0 | 0 | 0 | 0 |
| IMPACT | Q9P2X3 | 0 | 0 | 0 | 0 | 0 |
| IMPDH2 | P12268 | 352775.5 | 1002319.43 | 348091.8 | 372157.25 | 343224.3 |
| INA | Q16352 | 247144.384 | 403367.724 | 85323.984 | 58225.36 | 94979.63 |
| INF2 | Q27J81-2 | 112961.621 | 31714.193 | 27237.775 | 51195.71 | 0 |
| ING1 | Q9UK53-2 | 0 | 0 | 0 | 0 | 0 |
| ING3 | Q9NXR8 | 0 | 0 | 0 | 0 | 0 |
| INMT | O95050-2 | 0 | 0 | 0 | 0 | 0 |
| INO80B | Q9C086 | 0 | 0 | 0 | 0 | 0 |
| INPP1 | P49441 | 0 | 0 | 0 | 0 | 0 |
| INPP4A | Q96PE3-2 | 0 | 0 | 0 | 0 | 0 |
| INPP4B | O15327 | 0 | 0 | 122409.6 | 0 | 92654.625 |
| INPP5A | Q14642 | 0 | 0 | 0 | 0 | 0 |
| INPPL1 | O15357 | 0 | 36743.926 | 40884.953 | 50692.625 | 146974.93 |
| INPPL1 | O15357-2 | 0 | 0 | 0 | 0 | 0 |

| Gene | ID | s3_32 | s3_33 | s4_41 | s4_42 | s4_43 |
|---|---|---|---|---|---|---|
| INTS1 | Q8N201 | 0 | 21920.336 | 24576.365 | 0 | 0 |
| INTS10 | Q9NVR2 | 0 | 0 | 0 | 0 | 0 |
| INTS11 | Q5TA45-2 | 0 | 0 | 0 | 0 | 0 |
| INTS12 | Q96CB8 | 0 | 0 | 0 | 0 | 0 |
| INTS2 | Q9H0H0 | 0 | 0 | 0 | 0 | 0 |
| INTS3 | Q68E01-2 | 57907.848 | 0 | 0 | 0 | 68574.27 |
| INTS4 | Q96HW7 | 0 | 0 | 0 | 0 | 0 |
| INTS4 | Q96HW7-3 | 0 | 0 | 0 | 0 | 0 |
| INTS5 | Q6P9B9 | 0 | 0 | 0 | 0 | 0 |
| INTS6 | Q9UL03-3 | 0 | 0 | 0 | 0 | 0 |
| INTS7 | Q9NVH2-2 | 0 | 0 | 0 | 0 | 0 |
| INTS8 | Q75QN2-2 | 0 | 0 | 0 | 0 | 0 |
| INTS9 | Q9NV88-2 | 0 | 0 | 0 | 0 | 0 |
| IPO11 | Q9UI26-2 | 0 | 0 | 0 | 0 | 0 |
| IPO4 | Q8TEX9-2 | 72685.89 | 0 | 0 | 0 | 66693.76 |
| IPO5 | O00410 | 419195.745 | 490850.086 | 481355.87 | 283735.54 | 300166.25 |
| IPO5 | O00410-3 | 55772.445 | 49470.426 | 77400.62 | 43120.68 | 0 |
| IPO7 | O95373 | 149148.33 | 83555.125 | 200590.38 | 136499.44 | 150184.2 |
| IPO8 | O15397 | 0 | 0 | 0 | 0 | 0 |
| IPO8 | O15397-2 | 0 | 0 | 0 | 0 | 0 |
| IPO9 | Q96P70 | 234183.88 | 341983.2 | 229492.31 | 0 | 339437.16 |
| IQCD | Q96DY2-2 | 0 | 0 | 0 | 0 | 0 |
| IQGAP1 | P46940 | 637209.452 | 538559.7 | 555376.61 | 335388.65 | 559865.564 |
| IQGAP2 | Q13576 | 99237.24 | 224714.88 | 0 | 0 | 0 |
| IQGAP3 | Q86VI3 | 0 | 0 | 0 | 0 | 0 |
| IQSEC1 | Q6DN90-2 | 0 | 0 | 0 | 0 | 0 |
| IQSEC1 | Q6DN90-3 | 0 | 60166.824 | 0 | 39461.527 | 0 |
| IREB2 | P48200 | 0 | 0 | 0 | 0 | 0 |
| IRF2BP1 | Q8IU81 | 0 | 65394.523 | 0 | 0 | 0 |
| IRF2BP2 | Q7Z5L9-2 | 68163.984 | 54478.477 | 0 | 0 | 0 |
| IRF2BPL | Q9H1B7 | 81220.33 | 83493.414 | 0 | 0 | 0 |
| IRF3 | Q14653 | 0 | 0 | 0 | 0 | 0 |
| IRGQ | Q8WZA9 | 200291.33 | 0 | 261430 | 0 | 208672.62 |
| ISCA2 | Q86U28 | 0 | 0 | 0 | 0 | 0 |
| ISCU | Q9H1K1-2 | 0 | 0 | 0 | 0 | 0 |
| ISG15 | P05161 | 0 | 0 | 0 | 0 | 0 |
| ISLR | O14498 | 0 | 82397.25 | 0 | 0 | 166368.62 |
| ISOC1 | Q96CN7 | 139307.83 | 0 | 245240.75 | 0 | 180333.1 |
| ISOC2 | Q96AB3 | 0 | 0 | 110375.36 | 0 | 160661.38 |
| ISOC2 | Q96AB3-2 | 0 | 0 | 0 | 0 | 0 |
| IST1 | P53990 | 0 | 0 | 0 | 0 | 123964.57 |
| IST1 | P53990-2 | 0 | 0 | 0 | 0 | 0 |
| ISY1 | Q9ULR0-1 | 0 | 0 | 0 | 0 | 0 |

| Gene | ID | s3_32 | s3_33 | s4_41 | s4_42 | s4_43 |
|---|---|---|---|---|---|---|
| ISYNA1 | Q9NPH2-2 | 533670.7 | 725321.284 | 860975.255 | 507100.25 | 435964.3 |
| ITCH | Q96J02-2 | 0 | 0 | 0 | 0 | 0 |
| ITGA1 | P56199 | 47069.695 | 0 | 0 | 0 | 0 |
| ITGA10 | O75578 | 0 | 24359.86 | 0 | 0 | 0 |
| ITGA2 | P17301 | 95448.3 | 0 | 0 | 0 | 116622.77 |
| ITGA2B | P08514-3 | 0 | 0 | 0 | 0 | 0 |
| ITGA4 | P13612 | 0 | 0 | 0 | 0 | 0 |
| ITGA5 | P08648 | 302315.97 | 366323.604 | 241121.17 | 0 | 287740.03 |
| ITGA6 | P23229-2 | 0 | 47811.824 | 0 | 0 | 136108.42 |
| ITGA7 | Q13683-10 | 252201.88 | 0 | 455672.3 | 238480.34 | 444841.55 |
| ITGA7 | Q13683-3 | 57908.938 | 0 | 121930.33 | 50196.984 | 103323.75 |
| ITGA7 | Q13683-7 | 252201.88 | 0 | 455672.3 | 238480.34 | 444841.55 |
| ITGA8 | P53708 | 0 | 0 | 0 | 0 | 0 |
| ITGA9 | Q13797 | 0 | 0 | 0 | 0 | 0 |
| ITGAM | P11215-2 | 0 | 0 | 0 | 0 | 0 |
| ITGAV | P06756-3 | 208873.89 | 36445.832 | 160633.94 | 74628.07 | 179672.55 |
| ITGAV | P06756-2 | 0 | 0 | 0 | 0 | 0 |
| ITGB1 | P05556 | 624142.06 | 492048.22 | 642250.7 | 442495.1 | 555034.06 |
| ITGB1 | P05556-2 | 65069.523 | 78587.2 | 86225.45 | 84147.805 | 0 |
| ITGB1BP2 | Q9UKP3-2 | 113383.22 | 0 | 254877.25 | 214072.22 | 203261.28 |
| ITGB2 | P05107 | 0 | 0 | 0 | 0 | 0 |
| ITGB3 | P05106-2 | 0 | 0 | 0 | 0 | 0 |
| ITGB3BP | Q13352-2 | 0 | 0 | 0 | 0 | 0 |
| ITGB5 | P18084 | 0 | 0 | 0 | 0 | 0 |
| ITGB7 | P26010 | 0 | 0 | 0 | 0 | 0 |
| ITIH1 | P19827 | 782473.786 | 586425.181 | 493264.7 | 524198.824 | 410159.66 |
| ITIH2 | P19823 | 1095872.03 | 1092278.79 | 850923.5 | 724841.31 | 742591.685 |
| ITIH3 | Q06033-2 | 0 | 0 | 0 | 0 | 0 |
| ITIH4 | Q14624 | 0 | 0 | 0 | 0 | 0 |
| ITIH4 | Q14624-2 | 0 | 0 | 0 | 0 | 0 |
| ITIH5 | Q86UX2-2 | 0 | 28164.836 | 54581.867 | 51618.844 | 47925.055 |
| ITM2B | Q9Y287-2 | 0 | 0 | 0 | 0 | 0 |
| ITM2B | Q9Y287 | 0 | 0 | 0 | 0 | 0 |
| ITM2C | Q9NQX7-2 | 0 | 0 | 0 | 0 | 0 |
| ITPA | Q9BY32 | 137442.61 | 582107.56 | 226317.44 | 353708.03 | 154917.55 |
| ITPA | Q9BY32-2 | 0 | 0 | 0 | 0 | 0 |
| ITPK1 | Q13572-2 | 0 | 0 | 0 | 0 | 0 |
| ITPKA | P23677 | 0 | 0 | 0 | 0 | 0 |
| ITPR1 | Q14643-2 | 0 | 23398.236 | 0 | 0 | 0 |
| ITPR2 | Q14571 | 0 | 0 | 0 | 0 | 0 |
| ITPR3 | Q14573 | 29048.662 | 24227.406 | 0 | 0 | 0 |
| ITPRIP | Q8IWB1 | 0 | 0 | 0 | 0 | 0 |
| ITSN1 | Q15811-10 | 0 | 44495.863 | 0 | 0 | 0 |

| Gene | ID | s3_32 | s3_33 | s4_41 | s4_42 | s4_43 |
| --- | --- | --- | --- | --- | --- | --- |
| IVD | P26440 | 119888.76 | 0 | 196898.78 | 0 | 130137.74 |
| IVD | P26440-2 | 0 | 0 | 0 | 0 | 0 |
| IVL | P07476 | 0 | 0 | 0 | 0 | 0 |
| IWS1 | Q96ST2 | 0 | 0 | 0 | 0 | 0 |
| IWS1 | Q96ST2-2 | 0 | 0 | 0 | 0 | 0 |
| JAGN1 | Q8N5M9 | 0 | 0 | 0 | 0 | 0 |
| JAM3 | Q9BX67-2 | 155307.23 | 0 | 0 | 0 | 178443.39 |
| JCAD | Q9P266 | 0 | 0 | 0 | 0 | 0 |
| JCHAIN | P01591 | 0 | 0 | 0 | 0 | 0 |
| JMJD6 | Q6NYC1-2 | 0 | 0 | 0 | 0 | 0 |
| JPH1 | Q9HDC5 | 0 | 0 | 0 | 0 | 0 |
| JPH2 | Q9BR39 | 27983.35 | 28826.459 | 41418.367 | 107211.09 | 90587.07 |
| JPT1 | Q9UK76 | 0 | 0 | 0 | 0 | 0 |
| JPT2 | Q9H910-3 | 0 | 0 | 0 | 0 | 0 |
| JSRP1 | Q96MG2 | 118830.2 | 0 | 50893.02 | 0 | 150119 |
| JUN | P05412 | 0 | 0 | 0 | 0 | 0 |
| JUND | P17535 | 0 | 0 | 0 | 0 | 0 |
| JUP | P14923 | 283725.072 | 80489.149 | 74100.41 | 75637.65 | 161174.814 |
| KANK1 | Q14678-2 | 0 | 0 | 0 | 0 | 0 |
| KANK2 | Q63ZY3-2 | 0 | 0 | 0 | 0 | 0 |
| KANK2 | Q63ZY3-3 | 34619.414 | 53068.72 | 84951.03 | 84544.414 | 99151.12 |
| KANK4 | Q5T7N3 | 0 | 0 | 0 | 0 | 0 |
| KANSL1 | Q7Z3B3 | 0 | 0 | 0 | 0 | 0 |
| KARS1 | Q15046 | 255755.16 | 311617.5 | 366345.84 | 196824.36 | 323608.88 |
| KARS1 | Q15046-2 | 0 | 0 | 0 | 0 | 0 |
| KAT7 | O95251-5 | 0 | 0 | 0 | 0 | 0 |
| KAT7 | O95251-2 | 0 | 0 | 0 | 0 | 0 |
| KAT8 | Q9H7Z6-2 | 0 | 0 | 0 | 0 | 0 |
| KBTBD11 | O94819 | 0 | 0 | 0 | 0 | 0 |
| KCMF1 | Q9P0J7 | 0 | 0 | 0 | 0 | 0 |
| KCNIP3 | Q9Y2W7-2 | 0 | 0 | 0 | 0 | 0 |
| KCNJ11 | Q14654-2 | 0 | 0 | 0 | 0 | 0 |
| KCNMA1 | Q12791-2 | 0 | 0 | 0 | 0 | 0 |
| KCNQ1 | P51787-2 | 0 | 0 | 0 | 0 | 0 |
| KCT2 | Q8NC54 | 0 | 0 | 0 | 0 | 0 |
| KCTD1 | Q719H9 | 0 | 0 | 0 | 0 | 0 |
| KCTD12 | Q96CX2 | 1522224 | 3088936.92 | 1681475.32 | 1509140.855 | 1480439.475 |
| KCTD15 | Q96SI1 | 0 | 0 | 0 | 0 | 0 |
| KDELR1 | P24390 | 201510.22 | 222609.83 | 158357.12 | 0 | 116840.4 |
| KDELR1 | P24390-2 | 0 | 0 | 0 | 0 | 0 |
| KDELR2 | P33947 | 0 | 0 | 0 | 0 | 0 |
| KDM1A | O60341-2 | 0 | 0 | 0 | 0 | 0 |
| KDM1A | O60341 | 0 | 91055.5 | 45169.08 | 42683.562 | 0 |

| Gene | ID | s3_32 | s3_33 | s4_41 | s4_42 | s4_43 |
|---|---|---|---|---|---|---|
| KDM3B | Q7LBC6 | 0 | 0 | 0 | 0 | 0 |
| KDSR | Q06136 | 0 | 0 | 0 | 0 | 0 |
| KERA | O60938 | 396044.2 | 129154.49 | 1239095.876 | 1256626.75 | 1705783.64 |
| KHDRBS1 | Q07666 | 707015.385 | 655898.596 | 708160.36 | 587312.69 | 509153.75 |
| KHDRBS3 | O75525-2 | 0 | 0 | 0 | 0 | 0 |
| KHNYN | O15037 | 0 | 0 | 0 | 0 | 0 |
| KHSRP | Q92945 | 209908.64 | 929478.914 | 179983.78 | 199454.06 | 99353.56 |
| KIAA0100 | Q14667-2 | 0 | 0 | 0 | 0 | 0 |
| KIAA1217 | Q5T5P2-10 | 104308.53 | 0 | 0 | 0 | 0 |
| KIAA1671 | Q9BY89 | 0 | 0 | 0 | 0 | 0 |
| KIAA2013 | Q8IYS2-2 | 0 | 0 | 0 | 0 | 0 |
| KIDINS220 | Q9ULH0-3 | 0 | 0 | 0 | 0 | 0 |
| KIF11 | P52732 | 0 | 0 | 0 | 0 | 0 |
| KIF15 | Q9NS87-4 | 0 | 0 | 0 | 0 | 0 |
| KIF1B | O60333-2 | 0 | 0 | 0 | 0 | 0 |
| KIF20A | O95235 | 0 | 0 | 0 | 0 | 0 |
| KIF20A | O95235-2 | 0 | 0 | 0 | 0 | 0 |
| KIF20B | Q96Q89-3 | 0 | 0 | 0 | 0 | 0 |
| KIF20B | Q96Q89-2 | 0 | 0 | 0 | 0 | 0 |
| KIF23 | Q02241-2 | 0 | 0 | 0 | 0 | 0 |
| KIF2A | O00139-1 | 0 | 0 | 0 | 0 | 0 |
| KIF3B | O15066 | 0 | 0 | 0 | 0 | 0 |
| KIF4A | O95239 | 0 | 0 | 0 | 0 | 0 |
| KIF5B | P33176 | 298362.53 | 333932.276 | 436049.77 | 432341.31 | 390326.06 |
| KIF5C | O60282 | 374466.56 | 356077.97 | 334025.16 | 422651.2 | 259983.33 |
| KIFBP | Q96EK5 | 79916.8 | 0 | 0 | 0 | 0 |
| KIN | O60870-2 | 0 | 0 | 0 | 0 | 0 |
| KIRREL1 | Q96J84-2 | 0 | 30533.188 | 0 | 0 | 0 |
| KLC1 | Q07866-10 | 166740.105 | 267786.247 | 183093.05 | 201126.86 | 117513.266 |
| KLC1 | Q07866-3 | 118011.74 | 217646.83 | 183120.72 | 201133.2 | 119574.56 |
| KLC1 | Q07866-6 | 118011.74 | 217646.83 | 183120.72 | 201133.2 | 119574.56 |
| KLC4 | Q9NSK0-3 | 0 | 0 | 0 | 181190.5 | 0 |
| KLHDC8B | Q8IXV7 | 0 | 0 | 0 | 0 | 0 |
| KLHL31 | Q9H511 | 88426.71 | 0 | 0 | 0 | 119126.19 |
| KLHL40 | Q2TBA0 | 369599.314 | 98159.318 | 772732.26 | 427072.756 | 704389.84 |
| KLHL41 | O60662-2 | 1007656.6 | 238354.47 | 1472552.8 | 814964.2 | 1677422.4 |
| KLHL41 | O60662 | 457550.91 | 379734.56 | 763789.33 | 794500.37 | 726817.48 |
| KMT2A | Q03164-2 | 0 | 0 | 0 | 0 | 675943.44 |
| KMT2C | Q8NEZ4-2 | 0 | 0 | 0 | 0 | 0 |
| KNG1 | P01042-2 | 123720.49 | 0 | 0 | 0 | 135277.69 |
| KNOP1 | Q1ED39 | 0 | 0 | 0 | 0 | 0 |
| KNTC1 | P50748 | 0 | 0 | 0 | 0 | 0 |
| KPNA1 | P52294 | 154193.02 | 0 | 243160.34 | 40538.1 | 300515.196 |

| Gene | ID | s3_32 | s3_33 | s4_41 | s4_42 | s4_43 |
|---|---|---|---|---|---|---|
| KPNA2 | P52292 | 0 | 0 | 0 | 0 | 0 |
| KPNA3 | O00505 | 107966.836 | 0 | 125025.89 | 0 | 144756.06 |
| KPNA4 | O00629 | 486739.03 | 269670.6 | 491767.155 | 774915.384 | 582375.56 |
| KPNA6 | O60684 | 152961.16 | 0 | 173563.39 | 0 | 236706.62 |
| KPNB1 | Q14974 | 609742.462 | 633811.79 | 498919.934 | 258680.48 | 463056.88 |
| KPNB1 | Q14974-2 | 0 | 0 | 0 | 0 | 0 |
| KPRP | Q5T749 | 0 | 0 | 0 | 0 | 0 |
| KPTN | Q9Y664 | 0 | 0 | 0 | 0 | 0 |
| KRAS | P01116-2 | 227225.9 | 0 | 320179.03 | 0 | 301310.3 |
| KRI1 | Q8N9T8 | 0 | 0 | 0 | 0 | 0 |
| KRR1 | Q13601-2 | 0 | 0 | 0 | 0 | 0 |
| KRT1 | P04264 | 2726349.06 | 5512180.07 | 3635376.04 | 3596962.23 | 3688298.52 |
| KRT10 | P13645 | 1616605.57 | 3035175.285 | 2279449.315 | 2373818.06 | 2699471.87 |
| KRT13 | P13646-3 | 158639.263 | 10827.139 | 0 | 74672.67 | 163473.33 |
| KRT13 | P13646 | 294716.3 | 131993.78 | 46424.2 | 0 | 0 |
| KRT14 | P02533 | 396205.027 | 399312.996 | 524067.37 | 697412.436 | 451629.061 |
| KRT15 | O77727 | 127705.2 | 0 | 0 | 0 | 193158.11 |
| KRT15 | P19012 | 323918.666 | 124786.805 | 0 | 28296.605 | 0 |
| KRT16 | P08779 | 271235.975 | 357199.115 | 275937.84 | 375740.214 | 208578.42 |
| KRT17 | Q04695 | 533945.72 | 213858.99 | 0 | 18259.883 | 109785.62 |
| KRT18 | P05783 | 133911.1 | 144105.53 | 0 | 0 | 0 |
| KRT19 | P08727 | 819857.38 | 644798.22 | 0 | 0 | 31953.568 |
| KRT2 | P35908 | 2454785.52 | 2569927.33 | 3112933.084 | 2543568.58 | 3325320.2 |
| KRT23 | Q9C075-2 | 0 | 0 | 0 | 0 | 0 |
| KRT23 | Q9C075 | 0 | 0 | 0 | 0 | 0 |
| KRT3 | P12035 | 813932.1 | 389618.8 | 1659195.6 | 0 | 2430096.5 |
| KRT31 | Q15323 | 0 | 0 | 0 | 0 | 0 |
| KRT32 | Q14532 | 0 | 0 | 0 | 0 | 0 |
| KRT33A | O76009 | 0 | 0 | 0 | 0 | 0 |
| KRT33B | Q14525 | 0 | 0 | 0 | 0 | 0 |
| KRT34 | O76011 | 0 | 0 | 0 | 0 | 0 |
| KRT35 | Q92764 | 0 | 0 | 0 | 0 | 0 |
| KRT36 | O76013 | 0 | 0 | 0 | 0 | 0 |
| KRT4 | P19013 | 1293326.2 | 868020.09 | 177043.52 | 114762.35 | 0 |
| KRT5 | P13647 | 2439751.62 | 2470545.39 | 1822022.854 | 3040914.234 | 1673078.56 |
| KRT6A | P02538 | 2362100.46 | 2475437.98 | 1883019.14 | 2818134.214 | 1526588.505 |
| KRT6B | P04259 | 1948634.47 | 2174599.22 | 1776962.284 | 2791662.46 | 1661677.06 |
| KRT6C | P48668 | 1161539.86 | 2078690.73 | 1788174.67 | 2723213.55 | 1450754.31 |
| KRT7 | P08729 | 565228.3 | 742822.25 | 0 | 0 | 0 |
| KRT71 | Q3SY84 | 0 | 0 | 0 | 0 | 0 |
| KRT72 | Q14CN4-2 | 0 | 0 | 0 | 0 | 0 |
| KRT73 | Q86Y46 | 0 | 0 | 0 | 0 | 0 |
| KRT76 | Q01546 | 0 | 0 | 1652277 | 0 | 2419963.2 |

| Gene | ID | s3_32 | s3_33 | s4_41 | s4_42 | s4_43 |
|---|---|---|---|---|---|---|
| KRT77 | Q7Z794 | 0 | 0 | 0 | 0 | 53852.168 |
| KRT78 | Q8N1N4 | 0 | 0 | 0 | 0 | 0 |
| KRT79 | Q5XKE5 | 1184603.2 | 1638052.6 | 2518205.2 | 2951371.2 | 2481206.5 |
| KRT8 | P05787-2 | 4259512.76 | 1122262.94 | 0 | 117500.09 | 0 |
| KRT80 | Q6KB66-2 | 0 | 0 | 0 | 0 | 0 |
| KRT81 | Q14533 | 0 | 0 | 0 | 0 | 0 |
| KRT82 | Q9NSB4 | 0 | 0 | 0 | 0 | 0 |
| KRT83 | P78385 | 0 | 0 | 0 | 0 | 0 |
| KRT84 | Q9NSB2 | 0 | 0 | 0 | 0 | 0 |
| KRT85 | P78386 | 0 | 0 | 0 | 0 | 0 |
| KRT86 | O43790 | 0 | 0 | 0 | 0 | 0 |
| KRT9 | P35527 | 1735188.79 | 2353788.515 | 2320241.195 | 3339996.64 | 2729607.535 |
| KRTCAP2 | Q8N6L1-2 | 0 | 0 | 0 | 0 | 0 |
| KTN1 | Q86UP2-2 | 207139.967 | 449125.99 | 294745.964 | 380396.023 | 146986.3 |
| KYAT3 | Q6YP21-3 | 90735.05 | 0 | 0 | 0 | 0 |
| L1CAM | P32004-2 | 102997.59 | 0 | 0 | 0 | 0 |
| L1TD1 | Q5T7N2 | 0 | 0 | 0 | 0 | 0 |
| L2HGDH | Q9H9P8 | 0 | 0 | 0 | 0 | 0 |
| L3HYPDH | Q96EM0 | 0 | 0 | 0 | 0 | 62468.03 |
| L3MBTL3 | Q96JM7-2 | 0 | 0 | 0 | 0 | 0 |
| LACTB | P83111 | 0 | 0 | 0 | 0 | 76624.85 |
| LACTB | P83111-2 | 0 | 0 | 0 | 0 | 0 |
| LACTB2 | Q53H82 | 0 | 0 | 0 | 0 | 0 |
| LAMA1 | P25391 | 0 | 0 | 0 | 0 | 48108.7 |
| LAMA2 | P24043 | 113580.362 | 53145.363 | 148303.859 | 167384.047 | 171916.15 |
| LAMA4 | Q16363-2 | 374455.735 | 144619.262 | 427144.395 | 415295.304 | 340356.11 |
| LAMA5 | O15230 | 94233.609 | 40364.1 | 135625.3 | 94239.15 | 120795.234 |
| LAMB1 | P07942 | 583730.484 | 451751.16 | 622988.34 | 285302.19 | 624635 |
| LAMB2 | P55268 | 63872.72 | 61206.605 | 86386.34 | 123862.035 | 88745.52 |
| LAMC1 | P11047 | 515991.905 | 435329.23 | 498519.643 | 521523.84 | 447753.155 |
| LAMP1 | P11279 | 491403.62 | 408643.78 | 0 | 0 | 328701.12 |
| LAMP1 | P11279-2 | 0 | 0 | 0 | 0 | 0 |
| LAMP2 | P13473-2 | 469551.44 | 275950.97 | 711677.913 | 498342.2 | 647293.327 |
| LAMTOR1 | Q6IAA8 | 117176.17 | 0 | 0 | 0 | 0 |
| LAMTOR2 | Q9Y2Q5 | 177131.19 | 0 | 133396.42 | 75112.555 | 222092.33 |
| LAMTOR2 | Q9Y2Q5-2 | 0 | 0 | 0 | 0 | 0 |
| LAMTOR3 | Q9UHA4 | 0 | 0 | 0 | 0 | 0 |
| LAMTOR4 | Q0VGL1 | 0 | 0 | 0 | 0 | 0 |
| LAMTOR5 | O43504 | 0 | 0 | 0 | 0 | 0 |
| LANCL1 | O43813 | 395856.97 | 275886.66 | 424360.06 | 0 | 510387.16 |
| LANCL2 | Q9NS86 | 75984.36 | 0 | 0 | 0 | 114142.36 |
| LAP3 | P28838-2 | 167629.97 | 235990.88 | 182879.9 | 249712.6 | 180413.3 |
| LAP3 | P28838 | 0 | 0 | 0 | 0 | 0 |

| Gene | ID | s3_32 | s3_33 | s4_41 | s4_42 | s4_43 |
| --- | --- | --- | --- | --- | --- | --- |
| LARP1 | Q6PKG0 | 149071.34 | 216732.64 | 141643.05 | 0 | 127468.25 |
| LARP4 | Q71RC2-4 | 0 | 0 | 0 | 0 | 0 |
| LARP4B | Q92615 | 0 | 0 | 0 | 0 | 0 |
| LARP6 | Q9BRS8-2 | 0 | 0 | 0 | 0 | 0 |
| LARP7 | Q4G0J3-3 | 0 | 0 | 0 | 0 | 0 |
| LARS1 | Q9P2J5 | 267026.38 | 404895.38 | 256876.98 | 0 | 210499.77 |
| LARS1 | Q9P2J5-2 | 0 | 61767.953 | 0 | 0 | 0 |
| LAS1L | Q9Y4W2-2 | 0 | 0 | 0 | 0 | 0 |
| LASP1 | Q14847 | 85866.305 | 307409.03 | 0 | 0 | 83659.21 |
| LBH | Q53QV2 | 0 | 0 | 0 | 0 | 0 |
| LBR | Q14739 | 82209.664 | 114402.72 | 0 | 0 | 0 |
| LCMT1 | Q9UIC8-2 | 0 | 0 | 0 | 0 | 0 |
| LCN1 | P31025 | 0 | 0 | 0 | 0 | 0 |
| LCN2 | P80188 | 0 | 0 | 0 | 0 | 0 |
| LCP1 | P13796 | 302150.3 | 0 | 251734.8 | 0 | 282547.78 |
| LDAH | Q9H6V9-2 | 0 | 0 | 0 | 0 | 0 |
| LDB1 | Q86U70-2 | 0 | 54425.54 | 0 | 0 | 0 |
| LDB3 | O75112-2 | 1471921.677 | 712692.953 | 3441405.31 | 4454282.31 | 3057800.33 |
| LDB3 | O75112-6 | 1251377.32 | 638429.6 | 3259155.1 | 4327678.1 | 2770604.9 |
| LDB3 | O75112-4 | 39411.41 | 0 | 119879.48 | 178085.23 | 81246.586 |
| LDHA | P00338 | 866744.4 | 1757262.78 | 1205590.27 | 1165131.6 | 868432.7 |
| LDHB | P07195 | 1482779 | 2495618.5 | 1606874.86 | 1503984.432 | 1768297.067 |
| LDHD | Q86WU2-2 | 0 | 0 | 0 | 0 | 0 |
| LEF1 | Q9UJU2-5 | 0 | 0 | 0 | 0 | 0 |
| LEMD2 | Q8NC56 | 56795.184 | 60720.29 | 57713.31 | 42259.92 | 0 |
| LEMD3 | Q9Y2U8 | 38208.176 | 38268.902 | 40516.938 | 43374.254 | 0 |
| LENG8 | Q96PV6 | 0 | 0 | 0 | 0 | 0 |
| LEO1 | Q8WVC0-2 | 0 | 0 | 0 | 0 | 0 |
| LETM1 | O95202 | 136850.33 | 160915.19 | 0 | 0 | 0 |
| LGALS1 | P09382 | 9463250.22 | 16115740.7 | 7406659.42 | 9140696.12 | 8544426.09 |
| LGALS3 | P17931 | 0 | 110305.34 | 0 | 0 | 76972.87 |
| LGALS3BP | Q08380 | 0 | 0 | 0 | 0 | 0 |
| LGALS7 | P47929 | 237132.61 | 0 | 0 | 0 | 0 |
| LGALS9 | O00182-2 | 0 | 0 | 0 | 0 | 0 |
| LGALSL | Q3ZCW2 | 0 | 0 | 0 | 0 | 0 |
| LGMN | Q99538-2 | 0 | 0 | 0 | 0 | 0 |
| LGR4 | Q9BXB1-2 | 0 | 0 | 0 | 0 | 0 |
| LHPP | Q9H008 | 88701.27 | 0 | 133580.33 | 0 | 103845.11 |
| LHPP | Q9H008-2 | 0 | 0 | 0 | 0 | 0 |
| LHX9 | Q9NQ69-2 | 0 | 0 | 0 | 0 | 0 |
| LIG1 | P18858-2 | 0 | 0 | 0 | 0 | 0 |
| LIG3 | P49916-3 | 0 | 0 | 0 | 0 | 0 |
| LIMA1 | Q9UHB6-2 | 137582.89 | 573111.95 | 0 | 0 | 98454.22 |

| Gene | ID | s3_32 | s3_33 | s4_41 | s4_42 | s4_43 |
| --- | --- | --- | --- | --- | --- | --- |
| LIMCH1 | Q9UPQ0-10 | 0 | 47197.727 | 57033.965 | 62243.3 | 54770.82 |
| LIMCH1 | Q9UPQ0-3 | 0 | 50816.008 | 0 | 66456.33 | 0 |
| LIMD1 | Q9UGP4 | 0 | 46016.8 | 0 | 0 | 0 |
| LIMD2 | Q9BT23 | 0 | 0 | 0 | 0 | 0 |
| LIMS1 | P48059-2 | 255350.75 | 0 | 0 | 0 | 0 |
| LIN7C | Q9NUP9 | 0 | 0 | 0 | 0 | 0 |
| LINC01465 | Q8N7H1 | 0 | 0 | 0 | 0 | 0 |
| LINC02876 | F2Z3M2 | 0 | 0 | 0 | 0 | 0 |
| LIPE | Q05469-2 | 0 | 0 | 0 | 0 | 0 |
| LLGL1 | Q15334 | 0 | 0 | 0 | 0 | 0 |
| LMAN1 | P49257 | 94362.695 | 616611.674 | 62135.6 | 110901.15 | 48731.387 |
| LMAN2 | Q12907 | 629247.18 | 101345.33 | 556817.92 | 77193.8 | 422146.93 |
| LMAN2L | Q9H0V9-2 | 191786.65 | 54839.406 | 40836.996 | 0 | 102987.016 |
| LMCD1 | Q9NZU5 | 86089.875 | 441577 | 271233.53 | 540843.9 | 214532.34 |
| LMCD1 | Q9NZU5-2 | 0 | 0 | 0 | 0 | 0 |
| LMF1 | Q96S06-2 | 0 | 0 | 0 | 0 | 0 |
| LMF2 | Q9BU23-2 | 49440.69 | 62373.27 | 0 | 0 | 0 |
| LMNA | P02545 | 1436439.78 | 1370351.676 | 1195046.455 | 1397593.68 | 804697.18 |
| LMNA | P02545-2 | 1354655.8 | 1242803.2 | 1146031.03 | 1319930.18 | 858316.72 |
| LMNB1 | P20700 | 861279.24 | 1210157.72 | 729924.34 | 610685.76 | 690484.69 |
| LMNB2 | Q03252 | 613161.43 | 830742.11 | 550520.822 | 549167.98 | 496564.76 |
| LMO4 | P61968 | 0 | 0 | 0 | 0 | 0 |
| LMO7 | Q8WWI1-2 | 0 | 0 | 0 | 0 | 0 |
| LMO7 | Q8WWI1 | 49923.53 | 61756.89 | 99315.26 | 129281.07 | 108292.36 |
| LMOD1 | P29536-2 | 0 | 0 | 0 | 0 | 0 |
| LMOD2 | Q6P5Q4 | 0 | 0 | 0 | 155778.972 | 120667.03 |
| LMOD3 | Q0VAK6 | 148559.97 | 0 | 267519.16 | 531318.5 | 204857.55 |
| LMX1B | O60663-2 | 0 | 0 | 0 | 0 | 0 |
| LNPEP | Q9UIQ6 | 0 | 0 | 0 | 0 | 0 |
| LNPEP | Q9UIQ6-2 | 0 | 0 | 0 | 0 | 0 |
| LNPK | Q9C0E8-2 | 0 | 0 | 0 | 0 | 0 |
| LONP1 | P36776-2 | 302160.12 | 230314.1 | 354274.444 | 230955.67 | 211450.53 |
| LONRF1 | Q17RB8-2 | 0 | 0 | 0 | 0 | 0 |
| LOX | P28300 | 0 | 104449.69 | 65267.504 | 75634.57 | 106445.88 |
| LOXL1 | Q08397 | 0 | 80200.766 | 0 | 0 | 0 |
| LOXL2 | Q9Y4K0 | 0 | 58356.17 | 0 | 0 | 0 |
| LOXL3 | P58215 | 0 | 0 | 0 | 0 | 0 |
| LOXL4 | Q96JB6 | 0 | 0 | 0 | 0 | 0 |
| LPCAT1 | Q8NF37 | 0 | 49555.81 | 0 | 0 | 0 |
| LPCAT2 | Q7L5N7-2 | 67151.23 | 0 | 0 | 0 | 0 |
| LPCAT2 | Q7L5N7 | 0 | 0 | 0 | 0 | 0 |
| LPCAT3 | Q6P1A2-2 | 0 | 0 | 0 | 0 | 0 |
| LPCAT3 | Q6P1A2 | 0 | 36920.92 | 0 | 0 | 0 |

| Gene | ID | s3_32 | s3_33 | s4_41 | s4_42 | s4_43 |
| --- | --- | --- | --- | --- | --- | --- |
| LPGAT1 | Q92604 | 0 | 0 | 0 | 0 | 0 |
| LPP | Q93052 | 57786.566 | 36709.18 | 0 | 0 | 0 |
| LRBA | P50851-2 | 0 | 0 | 0 | 0 | 0 |
| LRG1 | P02750 | 0 | 0 | 0 | 0 | 0 |
| LRIG1 | Q96JA1-2 | 0 | 0 | 0 | 0 | 0 |
| LRP1 | Q07954 | 692281.644 | 839244.124 | 485033.271 | 419074.61 | 430560.3 |
| LRPAP1 | P30533 | 0 | 0 | 0 | 0 | 0 |
| LRPPRC | P42704 | 271402.44 | 293135.88 | 231434.5 | 0 | 183652.86 |
| LRRC17 | Q8N6Y2-2 | 0 | 0 | 0 | 0 | 0 |
| LRRC2 | Q9BYS8 | 0 | 0 | 0 | 0 | 0 |
| LRRC20 | Q8TCA0 | 0 | 0 | 0 | 0 | 0 |
| LRRC39 | Q96DD0-2 | 0 | 0 | 0 | 0 | 0 |
| LRRC40 | Q9H9A6 | 144855.08 | 0 | 168858.28 | 0 | 168752.17 |
| LRRC41 | Q15345-3 | 0 | 0 | 0 | 0 | 0 |
| LRRC47 | Q8N1G4 | 128159.34 | 588332.75 | 256289.55 | 281493.78 | 198552.7 |
| LRRC4B | Q9NT99 | 0 | 0 | 0 | 0 | 0 |
| LRRC57 | Q8N9N7 | 0 | 0 | 0 | 0 | 0 |
| LRRC59 | Q96AG4 | 367256.113 | 1381324.61 | 545747.5 | 0 | 679793.1 |
| LRRC75B | Q2VPJ9-2 | 0 | 0 | 0 | 0 | 0 |
| LRRC8D | Q7L1W4 | 0 | 0 | 0 | 0 | 0 |
| LRRFIP1 | Q32MZ4-2 | 119899.27 | 0 | 138245.83 | 0 | 0 |
| LRRFIP1 | Q32MZ4-4 | 119899.27 | 0 | 138245.83 | 0 | 0 |
| LRRFIP2 | Q9Y608-2 | 0 | 0 | 0 | 0 | 0 |
| LRRN1 | Q6UXK5 | 0 | 0 | 0 | 0 | 0 |
| LRRN4CL | Q8ND94 | 0 | 0 | 0 | 0 | 0 |
| LRSAM1 | Q6UWE0-3 | 0 | 0 | 0 | 0 | 0 |
| LRWD1 | Q9UFC0 | 0 | 0 | 0 | 0 | 0 |
| LSAMP | Q13449 | 0 | 0 | 0 | 0 | 0 |
| LSM1 | O15116 | 0 | 0 | 0 | 0 | 0 |
| LSM12 | Q3MHD2-2 | 200267.444 | 113633.984 | 102941.3 | 137942.69 | 86733.58 |
| LSM14A | Q8ND56-2 | 0 | 0 | 0 | 0 | 0 |
| LSM14B | Q9BX40 | 106204.73 | 0 | 0 | 49217.516 | 128402.68 |
| LSM14B | Q9BX40-2 | 106204.73 | 0 | 0 | 49217.516 | 128402.68 |
| LSM2 | Q9Y333 | 394771.16 | 896871.7 | 388726.38 | 768315.8 | 322959.3 |
| LSM3 | P62310 | 210467.38 | 0 | 0 | 378404.53 | 0 |
| LSM4 | Q9Y4Z0 | 0 | 0 | 0 | 0 | 0 |
| LSM5 | Q9Y4Y9 | 813673.75 | 1062274.4 | 1139910.4 | 1220387 | 924277.9 |
| LSM6 | P62312 | 0 | 0 | 0 | 0 | 0 |
| LSM7 | Q9UK45 | 199230.48 | 0 | 196305.56 | 0 | 327494.88 |
| LSM8 | O95777 | 518021.2 | 357707.5 | 599662.5 | 560639.25 | 441588.53 |
| LSP1 | P33241-2 | 0 | 0 | 0 | 0 | 0 |
| LSS | P48449-3 | 0 | 0 | 0 | 0 | 0 |
| LSS | P48449-2 | 0 | 0 | 0 | 0 | 0 |

| Gene | ID | s3_32 | s3_33 | s4_41 | s4_42 | s4_43 |
|---|---|---|---|---|---|---|
| LTA4H | P09960 | 275093.4 | 449224.78 | 415004.94 | 241674.3 | 272084.1 |
| LTA4H | P09960-2 | 0 | 0 | 0 | 0 | 0 |
| LTBP1 | Q14766-2 | 0 | 0 | 0 | 0 | 0 |
| LTBP1 | Q14766-4 | 0 | 65070.117 | 0 | 0 | 0 |
| LTBP1 | Q14766 | 0 | 80479.64 | 0 | 0 | 0 |
| LTBP2 | Q14767 | 0 | 0 | 0 | 0 | 0 |
| LTBP3 | Q9NS15-2 | 0 | 0 | 0 | 0 | 0 |
| LTBP4 | Q8N2S1-2 | 0 | 30551.508 | 0 | 0 | 0 |
| LTF | P02788 | 0 | 0 | 0 | 0 | 0 |
| LTN1 | O94822-3 | 0 | 0 | 0 | 0 | 0 |
| LTV1 | Q96GA3 | 0 | 0 | 0 | 0 | 0 |
| LUC7L | Q9NQ29-2 | 0 | 176867.86 | 0 | 0 | 0 |
| LUC7L2 | Q9Y383 | 0 | 590042 | 0 | 0 | 0 |
| LUC7L3 | O95232 | 111409.8 | 303593.44 | 0 | 0 | 0 |
| LUM | P51884 | 4526397.52 | 2943075.84 | 4010645.29 | 3792504.31 | 4665984.35 |
| LUZP1 | Q86V48-2 | 0 | 0 | 0 | 0 | 0 |
| LXN | Q9BS40 | 0 | 0 | 0 | 0 | 46516.87 |
| LYAR | Q9NX58 | 0 | 0 | 0 | 0 | 0 |
| LYPLA1 | O75608-2 | 99276.66 | 0 | 169910 | 0 | 159709.58 |
| LYPLA2 | O95372 | 0 | 0 | 0 | 0 | 81292.086 |
| LYPLAL1 | Q5VWZ2-2 | 0 | 0 | 0 | 0 | 0 |
| LYRM7 | Q5U5X0 | 0 | 0 | 0 | 0 | 0 |
| LYVE1 | Q9Y5Y7 | 0 | 0 | 0 | 0 | 0 |
| LYZ | P61626 | 0 | 0 | 0 | 0 | 0 |
| LZIC | Q8WZA0-2 | 375999.53 | 728370.1 | 401117 | 674524.3 | 396684.03 |
| LZTFL1 | Q9NQ48 | 0 | 0 | 0 | 0 | 0 |
| LZTFL1 | Q9NQ48-2 | 0 | 0 | 0 | 0 | 0 |
| M6PR | P20645 | 0 | 0 | 0 | 0 | 0 |
| MAB21L2 | Q9Y586 | 0 | 0 | 0 | 0 | 0 |
| MACF1 | Q9UPN3 | 156322.847 | 45549.22 | 231171.384 | 105373.447 | 178378.227 |
| MACF1 | Q9UPN3-3 | 116458.805 | 0 | 0 | 0 | 96795.734 |
| MACROD1 | Q9BQ69 | 218715.97 | 468357.94 | 330901.47 | 0 | 474643 |
| MACROH2A1 | O75367-2 | 422598.7 | 651521.7 | 591934.2 | 320044.38 | 585159 |
| MACROH2A2 | Q9P0M6 | 278539.03 | 435274.94 | 416422.38 | 0 | 451606.5 |
| MAD1L1 | Q9Y6D9 | 0 | 0 | 0 | 0 | 0 |
| MAD1L1 | Q9Y6D9-3 | 0 | 0 | 0 | 0 | 0 |
| MAD2L1 | Q13257 | 0 | 0 | 0 | 0 | 0 |
| MAF1 | Q9H063 | 0 | 0 | 0 | 0 | 0 |
| MAGED1 | Q9Y5V3-2 | 0 | 0 | 0 | 0 | 0 |
| MAGED2 | Q9UNF1 | 92934.33 | 397309.62 | 133792.52 | 157138.72 | 105590.41 |
| MAGED2 | Q9UNF1-2 | 0 | 31344.697 | 0 | 0 | 0 |
| MAGI2 | Q86UL8-2 | 0 | 0 | 0 | 0 | 0 |
| MAGOH | P61326-2 | 0 | 0 | 0 | 0 | 0 |

| Gene | ID | s3_32 | s3_33 | s4_41 | s4_42 | s4_43 |
| --- | --- | --- | --- | --- | --- | --- |
| MAGOH | P61326 | 0 | 0 | 0 | 0 | 0 |
| MAGOHB | Q96A72 | 232603.17 | 366976.9 | 215330.33 | 0 | 132141.5 |
| MAGT1 | Q9H0U3 | 0 | 0 | 0 | 0 | 0 |
| MAIP1 | Q8WWC4 | 0 | 0 | 0 | 0 | 0 |
| MAK16 | Q9BXY0 | 0 | 0 | 0 | 0 | 0 |
| MAN1A1 | P33908 | 0 | 0 | 0 | 0 | 0 |
| MAN1A2 | O60476 | 27576.678 | 26823.838 | 0 | 0 | 0 |
| MAN1B1 | Q9UKM7 | 0 | 13652.178 | 0 | 0 | 0 |
| MAN2A1 | Q16706 | 0 | 0 | 0 | 0 | 0 |
| MAN2B1 | O00754-2 | 120418.5 | 0 | 142148.88 | 0 | 122362.68 |
| MAN2C1 | Q9NTJ4-2 | 0 | 0 | 0 | 0 | 0 |
| MANF | P55145 | 0 | 0 | 98857.46 | 161327.06 | 0 |
| MAOA | P21397 | 0 | 0 | 0 | 0 | 0 |
| MAOB | P27338 | 0 | 0 | 0 | 0 | 0 |
| MAP1A | P78559 | 395236.78 | 0 | 544300.81 | 634898.332 | 488103.13 |
| MAP1B | P46821 | 1019234.98 | 1256531.117 | 586997.28 | 495154.385 | 564684.59 |
| MAP1LC3A | Q9H492-2 | 0 | 0 | 0 | 0 | 0 |
| MAP1LC3B2 | A6NCE7 | 0 | 737240.3 | 0 | 0 | 0 |
| MAP1S | Q66K74-2 | 213011.06 | 213325.62 | 219946.4 | 173358 | 243742.62 |
| MAP2 | P11137-3 | 0 | 0 | 0 | 0 | 0 |
| MAP2K1 | Q02750 | 1337020.1 | 480884.47 | 1599412.2 | 1260372.6 | 1948493.4 |
| MAP2K1 | Q02750-2 | 0 | 0 | 0 | 0 | 0 |
| MAP2K2 | P36507 | 212765.81 | 0 | 132699.62 | 0 | 312561.62 |
| MAP2K3 | P46734-2 | 127886.07 | 0 | 111902.63 | 0 | 122861.95 |
| MAP2K4 | P45985 | 0 | 0 | 0 | 0 | 0 |
| MAP2K6 | P52564 | 0 | 0 | 0 | 0 | 172784.14 |
| MAP2K6 | P52564-2 | 0 | 0 | 0 | 0 | 0 |
| MAP3K20 | Q9NYL2-2 | 86319.68 | 0 | 0 | 0 | 125198.8 |
| MAP3K5 | Q99683-2 | 0 | 0 | 0 | 0 | 0 |
| MAP3K7 | O43318-2 | 0 | 0 | 0 | 0 | 0 |
| MAP4 | P27816 | 692229.19 | 611953.395 | 813174.31 | 1032167.13 | 931537.91 |
| MAP4 | P27816-4 | 504265.594 | 47282.57 | 914440.288 | 1240433.19 | 584826.69 |
| MAP4 | P27816-5 | 684846.6 | 344872.1 | 542922.3 | 547458.94 | 703181.3 |
| MAP4 | P27816-6 | 0 | 0 | 0 | 40433.066 | 0 |
| MAP4K4 | O95819-6 | 0 | 0 | 0 | 0 | 0 |
| MAP4K4 | O95819-3 | 0 | 80056.93 | 65625.06 | 61622.4 | 93623.055 |
| MAP4K4 | O95819-4 | 0 | 0 | 0 | 0 | 0 |
| MAP4K5 | Q9Y4K4 | 0 | 0 | 0 | 0 | 0 |
| MAP7D1 | Q3KQU3 | 0 | 0 | 0 | 0 | 0 |
| MAP7D1 | Q3KQU3-2 | 0 | 57351.21 | 0 | 0 | 0 |
| MAPK1 | P28482 | 311259.5 | 115240.02 | 310266.2 | 340686.72 | 294125.8 |
| MAPK1 | P28482-2 | 0 | 0 | 0 | 0 | 0 |
| MAPK12 | P53778-2 | 0 | 0 | 0 | 0 | 0 |

| Gene | ID | s3_32 | s3_33 | s4_41 | s4_42 | s4_43 |
|---|---|---|---|---|---|---|
| MAPK14 | Q16539 | 102689.19 | 0 | 0 | 0 | 128243.51 |
| MAPK1IP1L | Q8NDC0 | 0 | 0 | 0 | 0 | 0 |
| MAPK3 | P27361-3 | 0 | 104432.945 | 0 | 0 | 252308.58 |
| MAPK3 | P27361-2 | 0 | 0 | 0 | 0 | 0 |
| MAPK7 | Q13164-2 | 0 | 0 | 0 | 0 | 0 |
| MAPK8 | P45983-2 | 0 | 0 | 0 | 0 | 0 |
| MAPK8IP3 | Q9UPT6 | 0 | 0 | 0 | 0 | 0 |
| MAPK9 | P45984-5 | 0 | 0 | 0 | 0 | 0 |
| MAPKAP1 | Q9BPZ7-2 | 0 | 0 | 0 | 0 | 0 |
| MAPKAPK2 | P49137-2 | 0 | 0 | 0 | 0 | 0 |
| MAPKAPK3 | Q16644 | 0 | 0 | 0 | 0 | 0 |
| MAPRE1 | Q15691 | 519595.44 | 1202463.9 | 630824.7 | 817816.4 | 539339.25 |
| MAPRE2 | Q15555 | 0 | 0 | 0 | 0 | 0 |
| MAPRE2 | Q15555-3 | 0 | 0 | 0 | 0 | 0 |
| MAPRE3 | Q9UPY8 | 0 | 0 | 0 | 0 | 0 |
| MAPT | P10636 | 65946.04 | 0 | 0 | 0 | 0 |
| MARCHF5 | Q9NX47 | 37693.59 | 37434.457 | 0 | 0 | 0 |
| MARCKS | P29966 | 167584.2 | 1524564.2 | 0 | 0 | 50358.12 |
| MARCKSL1 | P49006 | 0 | 255588.14 | 0 | 0 | 0 |
| MARK2 | Q7KZI7-13 | 0 | 0 | 0 | 0 | 0 |
| MARK3 | P27448-2 | 0 | 0 | 0 | 0 | 0 |
| MARS1 | P56192 | 218799.242 | 168141 | 0 | 0 | 171593.61 |
| MAT2A | P31153 | 191869.77 | 0 | 130875.87 | 0 | 178589.3 |
| MAT2A | P31153-2 | 0 | 0 | 0 | 0 | 0 |
| MAT2B | Q9NZL9 | 0 | 0 | 155281.02 | 0 | 122748.484 |
| MAT2B | Q9NZL9-2 | 0 | 0 | 0 | 0 | 0 |
| MATN1 | P21941 | 0 | 12578060.2 | 0 | 0 | 0 |
| MATN2 | O00339-3 | 85783.12 | 46097.176 | 90126.57 | 102402.77 | 96629.41 |
| MATN3 | O15232 | 0 | 2332103.236 | 0 | 0 | 0 |
| MATN4 | O95460-2 | 0 | 2536738.595 | 0 | 0 | 0 |
| MATR3 | P43243 | 971914.478 | 1610243.277 | 824247.83 | 854091.89 | 673408.61 |
| MAU2 | Q9Y6X3 | 0 | 0 | 0 | 0 | 0 |
| MAVS | Q7Z434-4 | 0 | 0 | 0 | 0 | 0 |
| MAVS | Q7Z434 | 37260.594 | 30261.451 | 0 | 29567.121 | 0 |
| MAX | P61244-2 | 0 | 0 | 0 | 0 | 0 |
| MAZ | P56270-2 | 0 | 0 | 0 | 0 | 0 |
| MB | P02144 | 659165.8 | 6764581.5 | 768039.9 | 910450.06 | 794373.5 |
| MB | P68082 | 0 | 0 | 0 | 0 | 0 |
| MBD1 | Q9UIS9-10 | 0 | 0 | 0 | 0 | 0 |
| MBD3 | O95983-2 | 0 | 0 | 0 | 0 | 0 |
| MBLAC2 | Q68D91-2 | 0 | 0 | 0 | 0 | 0 |
| MBNL1 | Q9NR56 | 54670.414 | 0 | 57230.195 | 53252.785 | 157925.245 |
| MBNL1 | Q9NR56-2 | 47073.203 | 0 | 57624.656 | 52333.53 | 143015.164 |

| Gene | ID | s3_32 | s3_33 | s4_41 | s4_42 | s4_43 |
|---|---|---|---|---|---|---|
| MBNL2 | Q5VZF2-2 | 0 | 0 | 0 | 0 | 0 |
| MBOAT7 | Q96N66-3 | 0 | 0 | 0 | 0 | 0 |
| MBTD1 | Q05BQ5-3 | 0 | 0 | 0 | 0 | 0 |
| MCAM | P43121 | 503057.7 | 337836 | 708937.3 | 495996.56 | 522692.38 |
| MCAT | Q8IVS2 | 0 | 0 | 0 | 0 | 0 |
| MCCC1 | Q96RQ3 | 83836.58 | 0 | 0 | 0 | 0 |
| MCCC2 | Q9HCC0-2 | 0 | 0 | 0 | 0 | 0 |
| MCEE | Q96PE7 | 0 | 0 | 0 | 0 | 0 |
| MCFD2 | Q8NI22-2 | 0 | 0 | 0 | 0 | 0 |
| MCM2 | P49736 | 463470.34 | 619512.34 | 228808.31 | 0 | 279557.66 |
| MCM3 | P25205-2 | 384419.78 | 537627.72 | 226459.22 | 0 | 219199.23 |
| MCM3AP | O60318-2 | 0 | 0 | 0 | 0 | 0 |
| MCM4 | P33991 | 317581.5 | 451721.95 | 203176.95 | 0 | 202594.89 |
| MCM5 | P33992 | 107205.78 | 651683.134 | 0 | 0 | 0 |
| MCM6 | Q14566 | 124560.9 | 440824.72 | 0 | 0 | 75497.1 |
| MCM7 | P33993 | 215673.67 | 609732.22 | 0 | 0 | 84834.75 |
| MCMBP | Q9BTE3-2 | 0 | 0 | 0 | 0 | 0 |
| MCRIP1 | C9JLW8 | 0 | 0 | 0 | 0 | 0 |
| MCTS1 | Q9ULC4-3 | 118168.33 | 0 | 139986.78 | 0 | 154108.08 |
| MCTS1 | Q9ULC4-2 | 0 | 0 | 0 | 0 | 0 |
| MCU | Q8NE86-3 | 57771.76 | 87179.59 | 126022.978 | 99598.625 | 86148.81 |
| MDC1 | Q14676-2 | 0 | 0 | 0 | 0 | 0 |
| MDH1 | P40925-3 | 816096.25 | 2024428.5 | 1702793.2 | 1708556.2 | 1159791.4 |
| MDH1B | Q5I0G3-2 | 0 | 0 | 0 | 0 | 0 |
| MDH2 | P40926 | 4136960.05 | 8857096.18 | 4803151.5 | 5793204.5 | 2920598.966 |
| MDK | P21741 | 0 | 0 | 0 | 0 | 0 |
| MDN1 | Q9NU22 | 31511.105 | 22325.688 | 23807.244 | 0 | 0 |
| MDP1 | Q86V88 | 0 | 0 | 0 | 0 | 0 |
| ME1 | P48163 | 0 | 0 | 0 | 0 | 0 |
| ME1 | P48163-2 | 0 | 0 | 0 | 0 | 0 |
| ME2 | P23368 | 187928.88 | 209042.83 | 0 | 0 | 160887.16 |
| ME2 | P23368-2 | 0 | 0 | 0 | 0 | 0 |
| ME3 | Q16798 | 0 | 0 | 0 | 0 | 0 |
| MEAF6 | Q9HAF1-2 | 0 | 40362.15 | 0 | 0 | 0 |
| MEAK7 | Q6P9B6 | 153528.66 | 0 | 0 | 0 | 0 |
| MECOM | Q03112-3 | 0 | 0 | 0 | 0 | 0 |
| MECOM | Q03112-1 | 0 | 0 | 0 | 0 | 0 |
| MECP2 | P51608-2 | 0 | 0 | 117275.375 | 0 | 0 |
| MECR | Q9BV79-2 | 0 | 0 | 0 | 0 | 0 |
| MED1 | Q15648 | 0 | 0 | 0 | 0 | 0 |
| MED10 | Q9BTT4 | 0 | 0 | 0 | 0 | 0 |
| MED11 | Q9P086 | 0 | 0 | 0 | 0 | 0 |
| MED14 | O60244 | 0 | 0 | 0 | 0 | 0 |

| Gene | ID | s3_32 | s3_33 | s4_41 | s4_42 | s4_43 |
|---|---|---|---|---|---|---|
| MED16 | Q9Y2X0-2 | 0 | 0 | 0 | 0 | 0 |
| MED17 | Q9NVC6 | 0 | 0 | 0 | 0 | 0 |
| MED19 | A0JLT2-2 | 0 | 0 | 0 | 0 | 0 |
| MED20 | Q9H944-2 | 0 | 0 | 0 | 0 | 0 |
| MED22 | Q15528-2 | 0 | 0 | 0 | 0 | 0 |
| MED23 | Q9ULK4-3 | 27223.818 | 24705.129 | 0 | 0 | 0 |
| MED24 | O75448-2 | 0 | 0 | 0 | 0 | 0 |
| MED28 | Q9H204 | 0 | 0 | 0 | 0 | 0 |
| MED4 | Q9NPJ6 | 0 | 44433.77 | 0 | 0 | 0 |
| MED4 | Q9NPJ6-2 | 0 | 0 | 0 | 0 | 0 |
| MED8 | Q96G25-2 | 0 | 0 | 0 | 0 | 0 |
| MEF2A | Q02078-2 | 0 | 0 | 0 | 0 | 0 |
| MEGF6 | O75095-2 | 0 | 7152.2964 | 0 | 0 | 0 |
| MEIS1 | O00470 | 0 | 0 | 0 | 0 | 0 |
| MELTF | P08582 | 0 | 0 | 0 | 0 | 0 |
| MEMO1 | Q9Y316-2 | 0 | 0 | 90498.63 | 0 | 0 |
| MEOX2 | P50222 | 0 | 0 | 0 | 0 | 0 |
| MEPCE | Q7L2J0 | 0 | 0 | 0 | 0 | 0 |
| MESD | Q14696 | 0 | 266116.94 | 0 | 0 | 53902.99 |
| MEST | Q5EB52-2 | 1709966.24 | 732863 | 151344.406 | 89029.766 | 1234079.4 |
| METAP1 | P53582 | 148609.61 | 408786.2 | 178968.34 | 245904.92 | 143357.69 |
| METAP2 | P50579 | 290952.5 | 335111.34 | 479810.6 | 271795.56 | 266579.12 |
| METAP2 | P50579-2 | 0 | 0 | 0 | 0 | 0 |
| METTL1 | Q9UBP6 | 0 | 0 | 0 | 0 | 0 |
| METTL1 | Q9UBP6-2 | 0 | 0 | 0 | 0 | 0 |
| METTL14 | Q9HCE5 | 0 | 0 | 0 | 0 | 0 |
| METTL15 | A6NJ78-2 | 0 | 0 | 0 | 0 | 0 |
| METTL16 | Q86W50 | 0 | 0 | 0 | 0 | 0 |
| METTL16 | Q86W50-2 | 0 | 0 | 0 | 0 | 0 |
| METTL26 | Q96S19 | 0 | 0 | 0 | 0 | 0 |
| METTL2B | Q6P1Q9-2 | 0 | 0 | 0 | 0 | 0 |
| METTL3 | Q86U44 | 0 | 0 | 0 | 0 | 0 |
| METTL7A | Q9H8H3 | 112041.77 | 0 | 290143.09 | 339133.28 | 163069.2 |
| MEX3A | A1L020 | 0 | 0 | 0 | 0 | 0 |
| MEX3B | Q6ZN04 | 0 | 0 | 0 | 0 | 0 |
| MEX3D | Q86XN8-2 | 0 | 0 | 0 | 0 | 0 |
| MFAP1 | P55081 | 0 | 0 | 0 | 0 | 0 |
| MFAP2 | P55001-2 | 72172.93 | 89661.38 | 25430.213 | 0 | 21079.34 |
| MFAP4 | P55083-2 | 89991.086 | 105124.17 | 119307.449 | 84049.77 | 112515.195 |
| MFAP5 | Q13361-2 | 0 | 0 | 0 | 0 | 0 |
| MFF | Q9GZY8-2 | 0 | 20217.75 | 0 | 0 | 0 |
| MFF | Q9GZY8 | 65215.277 | 42878.14 | 59232.875 | 62302.348 | 70376.52 |
| MFGE8 | Q08431-3 | 0 | 0 | 0 | 0 | 0 |

| Gene | ID | s3_32 | s3_33 | s4_41 | s4_42 | s4_43 |
|---|---|---|---|---|---|---|
| MFGE8 | Q08431 | 0 | 149277.38 | 0 | 0 | 0 |
| MFN1 | Q8IWA4 | 39258.477 | 34481.29 | 0 | 0 | 0 |
| MFN2 | O95140-2 | 0 | 0 | 0 | 0 | 0 |
| MFN2 | O95140 | 34819.69 | 31749.52 | 36093.41 | 0 | 0 |
| MFSD10 | Q14728 | 0 | 26765.5 | 0 | 0 | 0 |
| MGA | Q8IWI9-3 | 0 | 0 | 0 | 0 | 0 |
| MGAT1 | P26572 | 25483.09 | 35200.6 | 0 | 0 | 0 |
| MGAT2 | Q10469 | 0 | 0 | 0 | 0 | 0 |
| MGLL | Q99685 | 0 | 0 | 0 | 0 | 0 |
| MGMT | P16455 | 0 | 0 | 0 | 0 | 0 |
| MGP | P08493-2 | 0 | 0 | 0 | 0 | 0 |
| MGST1 | P10620-2 | 0 | 0 | 0 | 0 | 0 |
| MGST2 | Q99735 | 0 | 0 | 0 | 0 | 0 |
| MGST3 | O14880 | 93457.58 | 82154.27 | 106620.17 | 155360.67 | 71109.78 |
| MIA | Q16674 | 0 | 0 | 0 | 0 | 0 |
| MIA2 | Q96PC5-10 | 0 | 0 | 0 | 0 | 0 |
| MIA3 | Q5JRA6-2 | 38987.37 | 18113.354 | 0 | 131962.34 | 0 |
| MIB2 | Q96AX9-11 | 0 | 0 | 0 | 0 | 0 |
| MICAL1 | Q8TDZ2-4 | 126064.24 | 0 | 0 | 0 | 0 |
| MICALL1 | Q8N3F8 | 0 | 0 | 0 | 0 | 0 |
| MICOS10 | Q5TGZ0 | 0 | 0 | 0 | 0 | 0 |
| MICOS13 | Q5XKP0 | 81795.984 | 126187.58 | 113288.29 | 95781.43 | 105069.78 |
| MICU1 | Q9BPX6-2 | 0 | 0 | 47202.25 | 0 | 83882.99 |
| MICU2 | Q8IYU8 | 175514.064 | 49905.535 | 280555.77 | 0 | 228521.85 |
| MID1 | O15344-2 | 0 | 0 | 0 | 0 | 0 |
| MIDEAS | Q6PJG2 | 0 | 36121.043 | 0 | 0 | 0 |
| MIEN1 | Q9BRT3 | 0 | 0 | 0 | 0 | 0 |
| MIER1 | Q8N108-12 | 0 | 0 | 0 | 0 | 0 |
| MIF | P14174 | 185381.03 | 482992.25 | 0 | 0 | 596871.75 |
| MIGA1 | Q8NAN2-2 | 0 | 0 | 0 | 0 | 0 |
| MINPP1 | Q9UNW1 | 77122.84 | 0 | 0 | 0 | 0 |
| MIOS | Q9NXC5-2 | 0 | 0 | 0 | 0 | 0 |
| MKI67 | P46013 | 0 | 0 | 0 | 0 | 0 |
| MLEC | Q14165 | 87715.02 | 67363.99 | 84278.75 | 71201.34 | 0 |
| MLF1 | P58340 | 0 | 0 | 0 | 0 | 0 |
| MLF2 | Q15773 | 0 | 0 | 0 | 0 | 0 |
| MLH1 | P40692 | 0 | 0 | 0 | 0 | 0 |
| MLIP | Q5VWP3-2 | 0 | 0 | 0 | 51086.4 | 0 |
| MLIP | Q5VWP3-3 | 0 | 0 | 31862.297 | 77110.57 | 0 |
| MLIP | Q5VWP3-4 | 0 | 0 | 40914.875 | 70045.23 | 63958.055 |
| MLLT1 | Q03111 | 0 | 0 | 0 | 0 | 0 |
| MLLT11 | Q13015 | 0 | 0 | 0 | 0 | 0 |
| MLYCD | O95822-2 | 0 | 0 | 0 | 0 | 0 |

| Gene | ID | s3_32 | s3_33 | s4_41 | s4_42 | s4_43 |
|---|---|---|---|---|---|---|
| MMAA | Q8IVH4 | 0 | 0 | 0 | 0 | 0 |
| MMAB | Q96EY8 | 0 | 0 | 0 | 0 | 0 |
| MME | P08473 | 88059.266 | 38179.668 | 0 | 0 | 0 |
| MMP14 | P50281 | 0 | 0 | 0 | 0 | 0 |
| MMP2 | P08253-2 | 140480.84 | 0 | 232397.5 | 0 | 168021.4 |
| MMP8 | P22894 | 0 | 0 | 0 | 0 | 0 |
| MMP9 | P14780 | 0 | 0 | 0 | 0 | 0 |
| MMRN1 | Q13201 | 0 | 0 | 0 | 0 | 0 |
| MMRN2 | Q9H8L6 | 23881.182 | 0 | 0 | 0 | 65842.97 |
| MMS19 | Q96T76-8 | 0 | 23965.541 | 0 | 0 | 0 |
| MMTAG2 | Q9BU76-3 | 0 | 0 | 0 | 0 | 0 |
| MMUT | P22033 | 89069.72 | 0 | 0 | 0 | 68906.836 |
| MNAT1 | P51948 | 0 | 0 | 0 | 0 | 0 |
| MNDA | P41218 | 0 | 0 | 0 | 0 | 0 |
| MOB1B | Q7L9L4-2 | 0 | 0 | 0 | 0 | 0 |
| MOB3A | Q96BX8 | 0 | 0 | 0 | 0 | 0 |
| MOB4 | Q9Y3A3-2 | 0 | 0 | 0 | 0 | 0 |
| MOCS2 | O96007 | 0 | 0 | 0 | 0 | 0 |
| MOCS3 | O95396 | 0 | 0 | 0 | 0 | 72673.06 |
| MOGS | Q13724-2 | 157836.474 | 521648.185 | 124142.68 | 0 | 184492.6 |
| MON2 | Q7Z3U7-2 | 0 | 0 | 0 | 0 | 0 |
| MORC2 | Q9Y6X9-2 | 0 | 0 | 0 | 0 | 0 |
| MORC3 | Q14149 | 0 | 0 | 0 | 0 | 0 |
| MORF4L1 | Q9UBU8-2 | 0 | 0 | 0 | 0 | 0 |
| MOSPD1 | Q9UJG1-2 | 0 | 0 | 0 | 0 | 0 |
| MOSPD2 | Q8NHP6-2 | 0 | 0 | 0 | 0 | 0 |
| MOV10 | Q9HCE1 | 75419.65 | 142309.567 | 0 | 0 | 0 |
| MOXD1 | Q6UVY6-2 | 0 | 0 | 0 | 0 | 0 |
| MPC1 | Q9Y5U8 | 0 | 0 | 0 | 0 | 0 |
| MPC2 | O95563 | 0 | 0 | 0 | 0 | 0 |
| MPDU1 | O75352-2 | 0 | 0 | 0 | 0 | 0 |
| MPDZ | O75970-2 | 0 | 0 | 0 | 0 | 0 |
| MPDZ | O75970-3 | 0 | 0 | 0 | 0 | 0 |
| MPG | P29372-2 | 0 | 0 | 0 | 0 | 0 |
| MPHOSPH10 | O00566 | 204413.34 | 0 | 0 | 0 | 0 |
| MPHOSPH8 | Q99549 | 0 | 0 | 0 | 0 | 0 |
| MPHOSPH8 | Q99549-2 | 0 | 0 | 0 | 0 | 0 |
| MPI | P34949 | 125254.49 | 0 | 224223.64 | 251936 | 185478.58 |
| MPI | P34949-2 | 0 | 0 | 0 | 0 | 0 |
| MPO | P05164-2 | 0 | 0 | 0 | 0 | 0 |
| MPP1 | Q00013-2 | 0 | 0 | 0 | 0 | 0 |
| MPP3 | Q13368 | 0 | 0 | 0 | 0 | 0 |
| MPP6 | Q9NZW5 | 0 | 0 | 0 | 0 | 0 |

| Gene | ID | s3_32 | s3_33 | s4_41 | s4_42 | s4_43 |
|---|---|---|---|---|---|---|
| MPP7 | Q5T2T1 | 0 | 0 | 0 | 0 | 0 |
| MPPED2 | Q15777-2 | 0 | 0 | 0 | 0 | 0 |
| MPRIP | Q6WCQ1-2 | 0 | 0 | 0 | 0 | 0 |
| MPST | P25325-2 | 656182.9 | 498016.22 | 695370.5 | 556708.75 | 662636.44 |
| MPZ | P25189-2 | 0 | 0 | 0 | 54338.87 | 0 |
| MPZL1 | O95297-2 | 0 | 0 | 0 | 0 | 0 |
| MRC1 | P22897 | 70405.72 | 0 | 0 | 0 | 0 |
| MRC2 | Q9UBG0 | 483530.2 | 346992.655 | 549414 | 0 | 443899.28 |
| MRE11 | P49959-2 | 101481.13 | 0 | 144223.34 | 0 | 129547.26 |
| MRFAP1 | Q9Y605 | 0 | 0 | 0 | 0 | 0 |
| MRGBP | Q9NV56 | 0 | 0 | 0 | 0 | 0 |
| MRI1 | Q9BV20 | 0 | 0 | 0 | 0 | 0 |
| MRPL1 | Q9BYD6 | 0 | 0 | 0 | 0 | 0 |
| MRPL10 | Q7Z7H8-2 | 0 | 0 | 0 | 0 | 0 |
| MRPL11 | Q9Y3B7-2 | 0 | 0 | 0 | 0 | 0 |
| MRPL12 | P52815 | 190328.98 | 0 | 0 | 454226.53 | 158605.47 |
| MRPL13 | Q9BYD1 | 0 | 0 | 0 | 0 | 0 |
| MRPL14 | Q6P1L8 | 0 | 0 | 0 | 0 | 0 |
| MRPL15 | Q9P015 | 0 | 45270.836 | 0 | 0 | 0 |
| MRPL16 | Q9NX20 | 0 | 0 | 0 | 0 | 0 |
| MRPL17 | Q9NRX2 | 0 | 0 | 0 | 0 | 0 |
| MRPL19 | P49406 | 0 | 0 | 0 | 0 | 0 |
| MRPL2 | Q5T653 | 0 | 52766.027 | 0 | 0 | 0 |
| MRPL21 | Q7Z2W9 | 0 | 51165.754 | 48363.36 | 0 | 55458.164 |
| MRPL22 | Q9NWU5-2 | 0 | 0 | 0 | 0 | 0 |
| MRPL23 | Q16540 | 57450.562 | 54714.363 | 0 | 0 | 0 |
| MRPL24 | Q96A35 | 0 | 0 | 0 | 0 | 0 |
| MRPL3 | P09001 | 0 | 0 | 0 | 0 | 0 |
| MRPL37 | Q9BZE1 | 0 | 72865.54 | 0 | 0 | 0 |
| MRPL38 | Q96DV4-2 | 0 | 0 | 0 | 0 | 0 |
| MRPL39 | Q9NYK5-2 | 0 | 0 | 0 | 0 | 0 |
| MRPL4 | Q9BYD3 | 0 | 66133.79 | 44183.406 | 0 | 0 |
| MRPL40 | Q9NQ50 | 0 | 0 | 0 | 0 | 0 |
| MRPL41 | Q8IXM3 | 0 | 0 | 0 | 0 | 0 |
| MRPL44 | Q9H9J2 | 64401.855 | 80979.68 | 45300.914 | 41356.02 | 60448.543 |
| MRPL45 | Q9BRJ2 | 0 | 0 | 0 | 0 | 0 |
| MRPL46 | Q9H2W6 | 0 | 0 | 0 | 0 | 0 |
| MRPL47 | Q9HD33-2 | 0 | 0 | 0 | 0 | 0 |
| MRPL48 | Q96GC5-3 | 0 | 0 | 0 | 0 | 0 |
| MRPL49 | Q13405 | 0 | 0 | 0 | 0 | 0 |
| MRPL50 | Q8N5N7 | 0 | 133879.22 | 0 | 0 | 0 |
| MRPL51 | Q4U2R6 | 0 | 42599.684 | 0 | 0 | 0 |
| MRPL53 | Q96EL3 | 0 | 0 | 0 | 0 | 0 |

| Gene | ID | s3_32 | s3_33 | s4_41 | s4_42 | s4_43 |
| --- | --- | --- | --- | --- | --- | --- |
| MRPL57 | Q9BQC6 | 0 | 0 | 0 | 0 | 0 |
| MRPL9 | Q9BYD2 | 0 | 0 | 0 | 0 | 0 |
| MRPS10 | P82664 | 0 | 0 | 0 | 0 | 0 |
| MRPS11 | P82912-2 | 0 | 0 | 0 | 0 | 0 |
| MRPS17 | Q9Y2R5 | 0 | 0 | 0 | 0 | 0 |
| MRPS18A | Q9NVS2-2 | 0 | 0 | 0 | 0 | 0 |
| MRPS18B | Q9Y676 | 0 | 0 | 0 | 0 | 0 |
| MRPS21 | P82921 | 0 | 0 | 0 | 0 | 0 |
| MRPS22 | P82650 | 0 | 0 | 0 | 0 | 0 |
| MRPS23 | Q9Y3D9 | 0 | 0 | 0 | 0 | 0 |
| MRPS25 | P82663-2 | 0 | 0 | 0 | 0 | 0 |
| MRPS25 | P82663 | 0 | 0 | 0 | 0 | 0 |
| MRPS26 | Q9BYN8 | 61464.766 | 0 | 0 | 0 | 0 |
| MRPS27 | Q92552-2 | 63678.195 | 0 | 0 | 0 | 0 |
| MRPS28 | Q9Y2Q9 | 0 | 0 | 43833.04 | 0 | 103802.266 |
| MRPS31 | Q92665 | 0 | 0 | 0 | 0 | 0 |
| MRPS34 | P82930 | 0 | 0 | 0 | 0 | 0 |
| MRPS35 | P82673 | 0 | 0 | 0 | 0 | 0 |
| MRPS36 | P82909 | 0 | 0 | 0 | 0 | 0 |
| MRPS9 | P82933 | 0 | 0 | 0 | 0 | 0 |
| MRRF | Q96E11-3 | 0 | 0 | 0 | 0 | 598302.5 |
| MRTO4 | Q9UKD2 | 0 | 0 | 0 | 0 | 0 |
| MSANTD2 | Q6P1R3-3 | 0 | 0 | 0 | 0 | 0 |
| MSH2 | P43246 | 156147.81 | 0 | 104413.695 | 0 | 144804.53 |
| MSH3 | P20585 | 0 | 0 | 0 | 0 | 0 |
| MSH6 | P52701 | 0 | 0 | 0 | 0 | 0 |
| MSH6 | P52701-3 | 0 | 0 | 0 | 0 | 0 |
| MSI1 | O43347 | 0 | 50465.258 | 0 | 0 | 0 |
| MSI2 | Q96DH6-2 | 76207.82 | 360959.37 | 156845.28 | 262170.28 | 0 |
| MSL1 | Q68DK7 | 0 | 0 | 0 | 0 | 0 |
| MSLN | Q13421-4 | 0 | 0 | 0 | 0 | 0 |
| MSMO1 | Q15800-2 | 0 | 0 | 0 | 0 | 0 |
| MSN | P26038 | 1122871.4 | 874124.14 | 1016923.16 | 771400.5 | 854457.3 |
| MSRA | Q9UJ68-2 | 0 | 0 | 0 | 0 | 0 |
| MSRB3 | Q8IXL7-2 | 0 | 0 | 0 | 0 | 0 |
| MTA1 | Q13330 | 0 | 94784.49 | 0 | 0 | 0 |
| MTA1 | Q13330-3 | 0 | 0 | 0 | 0 | 0 |
| MTA2 | O94776 | 0 | 67044.34 | 0 | 0 | 0 |
| MTA3 | Q9BTC8-2 | 0 | 109498.4 | 0 | 0 | 0 |
| MTAP | Q13126 | 278779.3 | 481243.8 | 416659.28 | 700376.25 | 263874.1 |
| MTAP | Q13126-2 | 0 | 0 | 0 | 0 | 0 |
| MTARC2 | Q969Z3 | 0 | 0 | 0 | 0 | 0 |
| MT-ATP6 | P00846 | 0 | 0 | 0 | 0 | 0 |

| Gene | ID | s3_32 | s3_33 | s4_41 | s4_42 | s4_43 |
|---|---|---|---|---|---|---|
| MT-ATP8 | P03928 | 0 | 0 | 0 | 0 | 0 |
| MTCH1 | Q9NZJ7-2 | 52369.27 | 48841.24 | 0 | 44359.28 | 0 |
| MTCH2 | Q9Y6C9 | 74767.195 | 61786.477 | 150554.393 | 83094.05 | 56070.035 |
| MT-CO1 | P00395 | 113837.836 | 84937.06 | 161930.84 | 124601.56 | 120559.7 |
| MT-CO2 | P00403 | 260427.02 | 199434.19 | 387328.2 | 338623.6 | 280149.88 |
| MT-CO3 | P00414 | 0 | 0 | 0 | 0 | 0 |
| MT-CYB | P00156 | 0 | 0 | 0 | 0 | 0 |
| MTDH | Q86UE4 | 172574.69 | 28042.127 | 0 | 0 | 178192.5 |
| MTFR1L | Q9H019-3 | 0 | 44104.152 | 0 | 0 | 0 |
| MTG2 | Q9H4K7 | 0 | 0 | 0 | 0 | 0 |
| MTHFD1 | P11586 | 459552.8 | 468276.295 | 491901.16 | 365037.72 | 526407.155 |
| MTHFD1L | Q6UB35 | 0 | 0 | 0 | 0 | 0 |
| MTHFR | P42898-2 | 0 | 0 | 0 | 0 | 0 |
| MTHFS | P49914-2 | 0 | 0 | 0 | 0 | 0 |
| MTHFSD | Q2M296-2 | 0 | 0 | 0 | 0 | 0 |
| MTM1 | Q13496 | 0 | 0 | 0 | 0 | 0 |
| MTMR1 | Q13613-2 | 0 | 0 | 0 | 0 | 0 |
| MTMR12 | Q9C0I1-2 | 0 | 0 | 0 | 0 | 0 |
| MTMR2 | Q13614 | 0 | 0 | 0 | 0 | 0 |
| MTMR6 | Q9Y217-2 | 0 | 0 | 0 | 0 | 0 |
| MT-ND1 | P03886 | 60986.12 | 37333.81 | 82307.5 | 57132.777 | 0 |
| MT-ND2 | P03891 | 0 | 0 | 0 | 0 | 0 |
| MT-ND3 | P03897 | 0 | 0 | 0 | 0 | 0 |
| MT-ND4 | P03905 | 26886.373 | 30804.285 | 38277.535 | 52874.805 | 0 |
| MT-ND5 | P03915 | 48054.94 | 47986.926 | 0 | 86656.445 | 0 |
| MT-ND6 | P03923 | 0 | 0 | 0 | 0 | 0 |
| MTOR | P42345 | 30538.775 | 26178.822 | 162853.048 | 0 | 0 |
| MTPN | P58546 | 0 | 300070.28 | 84751.48 | 0 | 84676.33 |
| MTR | Q99707-2 | 96972.81 | 0 | 101804.68 | 0 | 108768.52 |
| MTRES1 | Q9P0P8 | 0 | 0 | 0 | 0 | 0 |
| MTREX | P42285 | 168307 | 0 | 0 | 0 | 0 |
| MTSS2 | Q765P7 | 0 | 0 | 0 | 0 | 0 |
| MTURN | Q8N3F0 | 0 | 0 | 0 | 0 | 0 |
| MTX1 | Q13505-3 | 0 | 0 | 0 | 0 | 0 |
| MTX1 | Q13505 | 43827.125 | 53417.465 | 0 | 0 | 0 |
| MTX2 | O75431 | 65767.74 | 80336.04 | 104281.89 | 78435.01 | 92969.43 |
| MTX3 | Q5HYI7 | 0 | 0 | 0 | 0 | 0 |
| MUC5B | Q9HC84 | 0 | 0 | 0 | 0 | 0 |
| MUSTN1 | Q8IVN3 | 0 | 0 | 0 | 0 | 0 |
| MVB12A | Q96EY5-2 | 0 | 44425.234 | 0 | 0 | 0 |
| MVB12B | Q9H7P6-2 | 0 | 0 | 0 | 0 | 0 |
| MVD | P53602 | 136120.67 | 0 | 0 | 0 | 115029.36 |
| MVK | Q03426 | 0 | 0 | 0 | 0 | 0 |

| Gene | ID | s3_32 | s3_33 | s4_41 | s4_42 | s4_43 |
|---|---|---|---|---|---|---|
| MVP | Q14764 | 0 | 0 | 0 | 0 | 84407.1 |
| MXRA5 | Q9NR99 | 155994.17 | 100696.22 | 0 | 0 | 0 |
| MXRA7 | P84157-2 | 0 | 0 | 0 | 0 | 0 |
| MXRA7 | P84157-3 | 0 | 0 | 0 | 0 | 0 |
| MXRA8 | Q9BRK3-2 | 0 | 0 | 0 | 0 | 0 |
| MYADM | Q96S97 | 44548.684 | 34113.3 | 90006.24 | 328892.22 | 110416.25 |
| MYBBP1A | Q9BQG0-2 | 75905.445 | 0 | 0 | 0 | 76329.02 |
| MYBPC1 | Q00872-4 | 4751501.315 | 1866586.787 | 13208164.77 | 13463331.18 | 10495054.69 |
| MYBPC1 | Q00872-6 | 4681836.4 | 1787266.28 | 13490228.25 | 13417447.5 | 10458550.84 |
| MYBPC1 | Q00872-7 | 4739568.496 | 1818207.652 | 13673920.69 | 13742928.12 | 10675930.95 |
| MYBPC2 | Q14324 | 195780.27 | 568680.56 | 1226141.4 | 957734.44 | 649082.62 |
| MYBPH | Q13203 | 513540.27 | 809909.74 | 588780.865 | 896272.74 | 679250.73 |
| MYCBP | Q99417 | 0 | 0 | 0 | 75917.98 | 64164.02 |
| MYCBP2 | O75592-2 | 0 | 21668.13 | 22519.791 | 0 | 0 |
| MYDGF | Q969H8 | 0 | 0 | 0 | 0 | 0 |
| MYEF2 | Q9P2K5-2 | 0 | 0 | 0 | 0 | 0 |
| MYEF2 | Q9P2K5 | 0 | 0 | 0 | 0 | 0 |
| MYG1 | Q9HB07 | 194732.9 | 0 | 285563.47 | 0 | 266663.38 |
| MYH1 | P12882 | 9501252.44 | 10732980.25 | 15778859.5 | 18265998.8 | 10722897.34 |
| MYH10 | P35580-2 | 2215378.246 | 2056077.876 | 1109130.417 | 812232.365 | 1246021.7 |
| MYH11 | P35749-2 | 1686313.013 | 1858948.85 | 750701.68 | 542240.147 | 789817.06 |
| MYH11 | P35749-3 | 124879.6 | 146441.92 | 128471.09 | 123514.55 | 115284.625 |
| MYH13 | Q9UKX3 | 13762186.28 | 14970360.07 | 25900455.34 | 30235716.75 | 16121494.56 |
| MYH14 | Q7Z406-2 | 939601.4 | 2695717.93 | 647243.473 | 190603.61 | 126539.86 |
| MYH15 | Q9Y2K3 | 0 | 0 | 0 | 0 | 0 |
| MYH2 | Q9UKX2 | 9719383.3 | 10890107.1 | 15764367.63 | 16878832.6 | 11581947.72 |
| MYH3 | P11055 | 22796679.3 | 27269022.8 | 41207256.74 | 36312691.1 | 29367874.38 |
| MYH4 | Q9Y623 | 13249114.12 | 13793417.86 | 23610073.05 | 24223561.64 | 17038137.98 |
| MYH6 | P13533 | 7701135.8 | 8900400.24 | 12580531.34 | 9521650.4 | 8815972.77 |
| MYH7 | P12883 | 8316451.05 | 5860301.74 | 14026512.5 | 8340756.4 | 8952859.42 |
| MYH7B | A7E2Y1 | 3345198.4 | 8982562.56 | 2920560.35 | 6112263.4 | 2931687.55 |
| MYH7B | A7E2Y1-3 | 0 | 0 | 0 | 0 | 0 |
| MYH8 | P13535 | 11394422.16 | 11266532.5 | 24111610.86 | 25873986.6 | 16447205.54 |
| MYH9 | P35579 | 2603889.14 | 2320590.662 | 1660018.205 | 1242677.55 | 1897984.305 |
| MYL1 | P05976 | 7888906.6 | 9587487.986 | 18375096.79 | 30088038.23 | 13029841.44 |
| MYL1 | P05976-2 | 6293541.94 | 9904375.38 | 15374972.01 | 28886263.48 | 10468556.56 |
| MYL10 | Q9BUA6 | 0 | 0 | 576241.4 | 0 | 642229.44 |
| MYL12B | O14950 | 1446635.64 | 1448687.83 | 1144606.91 | 1384254.6 | 713314.42 |
| MYL2 | P10916 | 2896640.8 | 2440626.8 | 11044984.78 | 7946575 | 6489917.14 |
| MYL3 | P08590 | 1178138.56 | 1724877.855 | 1598247.79 | 2061307.82 | 1371291.914 |
| MYL4 | P12829 | 2020516.6 | 5479610.195 | 2949533.706 | 7062399.95 | 2405072.84 |
| MYL5 | Q02045 | 2055660.9 | 1681089.5 | 5557179.914 | 15879960 | 2421990 |
| MYL6 | P60660 | 1400514.76 | 1521503.97 | 440104.855 | 1150289.216 | 563658.79 |

| Gene | ID | s3_32 | s3_33 | s4_41 | s4_42 | s4_43 |
|---|---|---|---|---|---|---|
| MYL6 | P60660-2 | 1406474.04 | 1565003.28 | 438739.76 | 1185486.053 | 567463.82 |
| MYL6B | P14649 | 2443455.06 | 2289760.38 | 4251679.498 | 3411514.333 | 2900430.19 |
| MYL9 | P24844 | 891291.5 | 982334.42 | 817678.39 | 1145121.31 | 490556.67 |
| MYLK | Q15746-11 | 0 | 0 | 0 | 0 | 0 |
| MYLK2 | Q9H1R3 | 0 | 0 | 137512.25 | 0 | 65307.086 |
| MYLPF | Q96A32 | 13086995.91 | 23542830.72 | 16912163.37 | 27238637.72 | 11977798.9 |
| MYO18A | Q92614-2 | 199609.103 | 93163.93 | 369844.249 | 78652.695 | 239912.96 |
| MYO18B | Q8IUG5 | 45452.324 | 0 | 57434.18 | 67106.2 | 64253 |
| MYO18B | Q8IUG5-2 | 23673.188 | 0 | 0 | 0 | 0 |
| MYO1B | O43795-2 | 251928.563 | 75564.04 | 286007.14 | 64523.234 | 223569.04 |
| MYO1C | O00159 | 276808.085 | 67345.52 | 242067.044 | 90566.44 | 264550.78 |
| MYO1C | O00159-2 | 0 | 0 | 24404.71 | 0 | 0 |
| MYO1D | O94832 | 0 | 0 | 0 | 0 | 0 |
| MYO1E | Q12965 | 0 | 0 | 0 | 0 | 0 |
| MYO1G | B0I1T2-3 | 0 | 0 | 0 | 0 | 0 |
| MYO5C | Q9NQX4 | 0 | 0 | 0 | 0 | 0 |
| MYO6 | Q9UM54-1 | 0 | 38503.766 | 0 | 0 | 0 |
| MYO9B | Q13459-2 | 0 | 0 | 0 | 0 | 0 |
| MYOC | Q99972 | 0 | 0 | 0 | 0 | 0 |
| MYOF | Q9NZM1-3 | 218223.11 | 0 | 300726.94 | 0 | 270722.25 |
| MYOF | Q9NZM1-2 | 0 | 86849.37 | 135252.36 | 0 | 101043.61 |
| MYOF | Q9NZM1-6 | 54056.3 | 52680.797 | 90333.76 | 80371.56 | 0 |
| MYOM1 | P52179-2 | 843229.066 | 465064.778 | 1368560.28 | 1350185.38 | 1011932.183 |
| MYOM1 | P52179 | 488657.94 | 297691.03 | 530944 | 595846.4 | 521861.6 |
| MYOM2 | P54296 | 754571.186 | 732426.013 | 1747196.1 | 1650378.175 | 1324210.71 |
| MYOM3 | Q5VTT5 | 526842.71 | 180700.33 | 965966.46 | 978608.155 | 724947.84 |
| MYOT | Q9UBF9 | 356159 | 285192.03 | 585966.133 | 502306.11 | 586525.58 |
| MYOZ1 | Q9NP98 | 597531.58 | 169314.28 | 1764935.667 | 2355659.66 | 1363142.66 |
| MYOZ2 | Q9NPC6 | 284277.864 | 66409.35 | 634647.24 | 548567.754 | 399755.52 |
| MYOZ3 | Q8TDC0-2 | 0 | 0 | 0 | 0 | 0 |
| MYOZ3 | Q8TDC0 | 0 | 0 | 0 | 0 | 0 |
| MYPN | Q86TC9 | 0 | 63571.547 | 55490.953 | 69916.23 | 71517.72 |
| MZT1 | Q08AG7 | 0 | 52263.953 | 0 | 56028.58 | 56479.055 |
| N4BP1 | O75113 | 0 | 0 | 0 | 0 | 0 |
| N4BP2 | Q86UW6-2 | 0 | 0 | 0 | 0 | 0 |
| NAA10 | P41227 | 0 | 0 | 0 | 0 | 0 |
| NAA10 | P41227-2 | 0 | 0 | 0 | 0 | 0 |
| NAA15 | Q9BXJ9 | 93890.02 | 0 | 142097.77 | 0 | 94012.79 |
| NAA25 | Q14CX7 | 0 | 0 | 0 | 0 | 0 |
| NAA50 | Q9GZZ1 | 0 | 0 | 0 | 0 | 0 |
| NAB2 | Q15742 | 0 | 0 | 0 | 0 | 0 |
| NABP2 | Q9BQ15 | 0 | 0 | 0 | 0 | 0 |
| NACA | E9PAV3 | 379290.125 | 527401.67 | 438271.68 | 642146.72 | 374454.236 |

| Gene | ID | s3_32 | s3_33 | s4_41 | s4_42 | s4_43 |
|---|---|---|---|---|---|---|
| NACA2 | Q9H009 | 0 | 0 | 0 | 0 | 0 |
| NACC1 | Q96RE7 | 0 | 0 | 0 | 0 | 0 |
| NADK2 | Q4G0N4 | 0 | 332677.9 | 0 | 0 | 0 |
| NADK2 | Q4G0N4-2 | 0 | 0 | 0 | 0 | 0 |
| NAE1 | Q13564-2 | 171733.73 | 252539.67 | 160738.02 | 0 | 189749.88 |
| NAF1 | Q96HR8-2 | 0 | 0 | 0 | 0 | 0 |
| NAGA | P17050 | 71377.17 | 0 | 82148.2 | 0 | 0 |
| NAGK | Q9UJ70 | 166929.48 | 0 | 179581.88 | 0 | 129145.62 |
| NAGK | Q9UJ70-2 | 0 | 0 | 0 | 0 | 0 |
| NAGLU | P54802 | 0 | 0 | 0 | 0 | 0 |
| NAMPT | P43490 | 88920.25 | 0 | 116280.05 | 0 | 110831.46 |
| NANP | Q8TBE9 | 0 | 0 | 0 | 0 | 0 |
| NANS | Q9NR45 | 250556.88 | 522668.12 | 340336.62 | 314786.94 | 311559.56 |
| NAP1L1 | P55209-2 | 950235.9 | 2471620.2 | 680374.44 | 927564.94 | 391098.4 |
| NAP1L4 | Q99733-2 | 501782.72 | 787324.8 | 523284.2 | 792227.94 | 281535.75 |
| NAPA | P54920 | 178253.39 | 332483.6 | 201924.86 | 324887.53 | 202064.88 |
| NAPG | Q99747-2 | 0 | 0 | 0 | 0 | 0 |
| NAPRT | Q6XQN6-2 | 69603.2 | 0 | 126838.97 | 0 | 0 |
| NARS1 | O43776 | 277187.47 | 564780.75 | 251929.31 | 0 | 354701.5 |
| NASP | P49321 | 556475.3 | 1521823.748 | 435101.03 | 351223.34 | 371838.25 |
| NASP | P49321-4 | 501237.6 | 1264314.1 | 389562.28 | 320372.16 | 303498.38 |
| NAT10 | Q9H0A0 | 0 | 0 | 0 | 0 | 0 |
| NAT10 | Q9H0A0-2 | 0 | 0 | 0 | 0 | 0 |
| NAXD | Q8IW45 | 0 | 0 | 0 | 0 | 0 |
| NAXD | Q8IW45-2 | 0 | 0 | 0 | 0 | 0 |
| NAXE | Q8NCW5-2 | 0 | 371660.06 | 0 | 0 | 0 |
| NBAS | A2RRP1-2 | 0 | 0 | 0 | 0 | 0 |
| NBAS | A2RRP1 | 35578.95 | 34245.277 | 0 | 31419.578 | 0 |
| NBN | O60934 | 0 | 0 | 0 | 0 | 0 |
| NBPF19 | A0A087WUL8 | 0 | 0 | 0 | 0 | 0 |
| NBPF9 | P0DPF3 | 0 | 0 | 0 | 0 | 0 |
| NCALD | P61601 | 127946.555 | 0 | 179589.8 | 0 | 152099.23 |
| NCAM1 | P13591-1 | 566906.722 | 684875.16 | 582502.48 | 472491.61 | 262460.4 |
| NCAM2 | O15394 | 0 | 0 | 0 | 0 | 0 |
| NCAPD2 | Q15021 | 0 | 0 | 0 | 0 | 0 |
| NCAPG | Q9BPX3 | 0 | 24254.6 | 0 | 0 | 0 |
| NCAPH | Q15003 | 0 | 0 | 0 | 0 | 0 |
| NCBP1 | Q09161 | 90369.76 | 21662.35 | 119581 | 0 | 94685.15 |
| NCBP2 | P52298 | 0 | 0 | 0 | 0 | 0 |
| NCBP3 | Q53F19 | 0 | 0 | 0 | 0 | 0 |
| NCBP3 | Q53F19-2 | 0 | 0 | 0 | 0 | 0 |
| NCCRP1 | Q6ZVX7 | 0 | 0 | 0 | 0 | 0 |
| NCDN | Q9UBB6-2 | 0 | 0 | 0 | 0 | 0 |

| Gene | ID | s3_32 | s3_33 | s4_41 | s4_42 | s4_43 |
|---|---|---|---|---|---|---|
| NCEH1 | Q6PIU2-2 | 0 | 0 | 0 | 0 | 0 |
| NCF1B | A6NI72 | 0 | 0 | 0 | 0 | 0 |
| NCK1 | P16333 | 0 | 0 | 0 | 0 | 0 |
| NCK2 | O43639 | 0 | 0 | 0 | 0 | 0 |
| NCKAP1 | Q9Y2A7-2 | 89635.34 | 32950.098 | 0 | 0 | 0 |
| NCL | P19338 | 1992925.4 | 2809428.42 | 1830390.91 | 1822326.6 | 1364548.2 |
| NCLN | Q969V3-2 | 34590.8 | 35998.46 | 0 | 0 | 0 |
| NCOA5 | Q9HCD5 | 86804.81 | 74939.9 | 0 | 0 | 0 |
| NCOR1 | O75376-2 | 0 | 0 | 0 | 0 | 0 |
| NCOR2 | Q9Y618-4 | 0 | 43653.8 | 0 | 0 | 0 |
| NCS1 | P62166 | 0 | 0 | 0 | 0 | 0 |
| NCSTN | Q92542-2 | 34360.44 | 33629.523 | 33036.695 | 0 | 0 |
| NDC1 | Q9BTX1-2 | 39869.26 | 35378.93 | 0 | 0 | 0 |
| NDE1 | Q9NXR1-1 | 0 | 0 | 0 | 0 | 0 |
| NDEL1 | Q9GZM8-2 | 0 | 0 | 0 | 0 | 0 |
| NDFIP1 | Q9BT67-2 | 0 | 0 | 0 | 0 | 0 |
| NDRG1 | Q92597 | 0 | 0 | 0 | 0 | 0 |
| NDRG2 | Q9UN36 | 329221.38 | 828202.2 | 750646.06 | 884162.4 | 323231.47 |
| NDRG2 | Q9UN36-3 | 0 | 0 | 0 | 0 | 0 |
| NDRG3 | Q9UGV2 | 76738.63 | 0 | 0 | 0 | 74552.16 |
| NDUFA1 | O15239 | 0 | 31601.89 | 0 | 0 | 0 |
| NDUFA10 | O95299 | 383057.34 | 385231.182 | 511298 | 32422.777 | 490740.062 |
| NDUFA10 | O95299-2 | 0 | 0 | 0 | 0 | 0 |
| NDUFA11 | Q86Y39-2 | 0 | 0 | 0 | 0 | 0 |
| NDUFA11 | Q86Y39 | 109950.38 | 122489.44 | 103067.87 | 104615.43 | 115836.336 |
| NDUFA12 | Q9UI09 | 0 | 79962.63 | 0 | 0 | 0 |
| NDUFA13 | Q9P0J0-2 | 0 | 0 | 0 | 0 | 0 |
| NDUFA13 | Q9P0J0 | 162656.19 | 169651.9 | 56699.57 | 54009.727 | 56186.54 |
| NDUFA2 | O43678 | 61628.66 | 51374.54 | 52842.297 | 157160.387 | 0 |
| NDUFA3 | O95167 | 0 | 0 | 0 | 49209.418 | 0 |
| NDUFA4 | O00483 | 0 | 97171.77 | 0 | 0 | 0 |
| NDUFA5 | Q16718 | 0 | 0 | 0 | 0 | 0 |
| NDUFA5 | Q16718-2 | 0 | 0 | 0 | 0 | 0 |
| NDUFA6 | P56556 | 0 | 0 | 0 | 0 | 0 |
| NDUFA7 | O95182 | 0 | 0 | 0 | 0 | 0 |
| NDUFA8 | P51970 | 0 | 195321.72 | 193396.52 | 240210.586 | 211242.42 |
| NDUFA9 | Q16795 | 174348.82 | 101070.906 | 139701.628 | 119812.96 | 120258.766 |
| NDUFAB1 | O14561 | 69021.125 | 1359000.34 | 0 | 0 | 0 |
| NDUFAF1 | Q9Y375 | 0 | 0 | 0 | 0 | 0 |
| NDUFAF3 | Q9BU61 | 0 | 56509.938 | 0 | 0 | 0 |
| NDUFAF4 | Q9P032 | 0 | 0 | 0 | 48149.516 | 0 |
| NDUFAF5 | Q5TEU4 | 0 | 0 | 0 | 0 | 0 |
| NDUFAF6 | Q330K2-2 | 0 | 0 | 0 | 0 | 0 |

| Gene | ID | s3_32 | s3_33 | s4_41 | s4_42 | s4_43 |
| --- | --- | --- | --- | --- | --- | --- |
| NDUFB1 | O75438 | 0 | 0 | 0 | 0 | 0 |
| NDUFB10 | O96000 | 106998.266 | 122407.72 | 50808.633 | 0 | 0 |
| NDUFB11 | Q9NX14-2 | 0 | 0 | 0 | 0 | 0 |
| NDUFB2 | O95178 | 0 | 0 | 0 | 0 | 0 |
| NDUFB3 | O43676 | 0 | 0 | 0 | 0 | 0 |
| NDUFB4 | O95168-2 | 112008.1 | 105708.75 | 0 | 0 | 0 |
| NDUFB5 | O43674 | 0 | 36372.363 | 39998.016 | 34016.375 | 57039.508 |
| NDUFB5 | O43674-2 | 24631.277 | 0 | 0 | 0 | 0 |
| NDUFB6 | O95139 | 0 | 53872.066 | 0 | 0 | 0 |
| NDUFB7 | P17568 | 0 | 40396.387 | 60058.957 | 45417.6 | 66674.7 |
| NDUFB8 | O95169 | 0 | 0 | 0 | 0 | 0 |
| NDUFB8 | O95169-3 | 0 | 0 | 0 | 33592.387 | 0 |
| NDUFB9 | Q9Y6M9 | 101430.08 | 0 | 0 | 0 | 0 |
| NDUFC2 | O95298 | 0 | 0 | 0 | 0 | 0 |
| NDUFS1 | P28331-2 | 527583.106 | 911847.674 | 547318.65 | 590062.85 | 435795.73 |
| NDUFS2 | O75306 | 324713.13 | 148480.664 | 319168.4 | 142246.86 | 313532.17 |
| NDUFS3 | O75489 | 311454.85 | 378306.905 | 284579.425 | 319845.43 | 239021.664 |
| NDUFS4 | O43181 | 0 | 0 | 0 | 0 | 0 |
| NDUFS5 | O43920 | 0 | 54416.246 | 0 | 0 | 0 |
| NDUFS6 | O75380 | 88460.18 | 0 | 94573.59 | 76526.08 | 144262 |
| NDUFS7 | O75251 | 0 | 22180.855 | 42196.266 | 0 | 0 |
| NDUFS7 | O75251-2 | 0 | 0 | 0 | 0 | 0 |
| NDUFS8 | O00217 | 62324.152 | 62858.086 | 61760.85 | 70206.81 | 76879.34 |
| NDUFV1 | P49821-2 | 206453.84 | 341634.73 | 305897.76 | 84233.5 | 339001.24 |
| NDUFV2 | P19404 | 108065.586 | 0 | 80550.11 | 70799.39 | 101240.83 |
| NDUFV3 | P56181-2 | 0 | 0 | 0 | 0 | 0 |
| NDUFV3 | P56181 | 0 | 0 | 0 | 0 | 0 |
| NEB | P20929-2 | 2030672.03 | 1088839.86 | 1748641.27 | 2066221.5 | 1475616.94 |
| NEB | P20929-3 | 1880542.2 | 1088839.86 | 1541754.65 | 2066221.5 | 1373407 |
| NEBL | O76041 | 0 | 0 | 0 | 0 | 0 |
| NEBL | O76041-2 | 0 | 0 | 0 | 0 | 0 |
| NECAP1 | Q8NC96 | 0 | 0 | 0 | 0 | 96128.34 |
| NECAP1 | Q8NC96-2 | 0 | 31553.732 | 0 | 0 | 0 |
| NECAP2 | Q9NVZ3-2 | 63335.613 | 0 | 0 | 0 | 0 |
| NECTIN1 | Q15223 | 0 | 0 | 0 | 0 | 0 |
| NECTIN2 | Q92692-2 | 0 | 0 | 0 | 0 | 0 |
| NECTIN3 | Q9NQS3-2 | 0 | 0 | 0 | 0 | 0 |
| NEDD1 | Q8NHV4-2 | 0 | 54077.402 | 0 | 0 | 0 |
| NEDD4 | P46934-4 | 0 | 39321.934 | 55843.902 | 38844.324 | 0 |
| NEDD4L | Q96PU5-2 | 0 | 0 | 0 | 0 | 0 |
| NEDD8 | Q15843 | 0 | 0 | 0 | 0 | 70972.94 |
| NEFH | P12036-2 | 200475.728 | 265149.71 | 71882.195 | 46819.516 | 79673.22 |
| NEFL | P07196 | 320266.45 | 467371.796 | 95873.766 | 107042.07 | 96603.09 |

| Gene | ID | s3_32 | s3_33 | s4_41 | s4_42 | s4_43 |
|---|---|---|---|---|---|---|
| NEFM | P07197 | 507607 | 527779.66 | 100239.11 | 87762.74 | 113940.125 |
| NEGR1 | Q7Z3B1 | 0 | 0 | 0 | 0 | 0 |
| NEK6 | Q9HC98 | 0 | 0 | 0 | 0 | 0 |
| NEK7 | Q8TDX7 | 0 | 0 | 0 | 0 | 0 |
| NEK9 | Q8TD19 | 0 | 0 | 0 | 0 | 66584.8 |
| NELFA | Q9H3P2 | 0 | 0 | 0 | 0 | 0 |
| NELFB | Q8WX92-2 | 0 | 0 | 0 | 0 | 0 |
| NELFCD | Q8IXH7-4 | 0 | 0 | 0 | 0 | 0 |
| NELFE | P18615-3 | 79297.21 | 0 | 89987.76 | 0 | 77063.04 |
| NEMF | O60524-3 | 0 | 0 | 0 | 0 | 0 |
| NENF | Q9UMX5 | 0 | 0 | 0 | 0 | 0 |
| NEO1 | Q92859-2 | 0 | 0 | 0 | 0 | 0 |
| NES | P48681 | 2631723.27 | 2990146.18 | 2689595.59 | 3258433.47 | 1663881.84 |
| NEXN | Q0ZGT2 | 232075.03 | 301821.1 | 643922.4 | 1091483.4 | 493187.03 |
| NEXN | Q0ZGT2-2 | 232074.48 | 348500.62 | 693295.045 | 1174815.91 | 537152.95 |
| NF1 | P21359-2 | 0 | 0 | 0 | 0 | 0 |
| NFATC1 | O95644-4 | 0 | 0 | 0 | 0 | 0 |
| NFATC4 | Q14934-2 | 0 | 24547.684 | 0 | 0 | 0 |
| NFIA | Q12857-3 | 0 | 40298.703 | 49225.402 | 61015.305 | 197602.773 |
| NFIB | O00712-4 | 128955.51 | 0 | 0 | 0 | 0 |
| NFIB | O00712 | 0 | 70736.98 | 50605.44 | 70906.86 | 61228.355 |
| NFIC | P08651-2 | 114296.53 | 41192.617 | 63606.1 | 69546.945 | 197039.856 |
| NFIX | Q14938-4 | 166767 | 0 | 128214.53 | 0 | 181801.45 |
| NFIX | Q14938-6 | 0 | 46915.605 | 65966.27 | 76514.266 | 82746.375 |
| NFKB1 | P19838-2 | 71727.22 | 38701.363 | 0 | 0 | 0 |
| NFKB2 | Q00653-4 | 0 | 0 | 0 | 0 | 0 |
| NFRKB | Q6P4R8-2 | 0 | 0 | 0 | 0 | 0 |
| NFS1 | Q9Y697-2 | 0 | 0 | 0 | 0 | 39422.484 |
| NFU1 | Q9UMS0-3 | 0 | 0 | 0 | 0 | 0 |
| NFXL1 | Q6ZNB6-2 | 0 | 0 | 0 | 0 | 0 |
| NFYA | P23511-2 | 0 | 0 | 0 | 0 | 0 |
| NFYB | P25208 | 0 | 0 | 0 | 0 | 0 |
| NFYC | Q13952-2 | 0 | 0 | 0 | 0 | 0 |
| NGDN | Q8NEJ9-2 | 0 | 0 | 0 | 0 | 0 |
| NGFR | P08138 | 0 | 357735.6 | 0 | 0 | 0 |
| NGFR | P08138-2 | 0 | 0 | 0 | 0 | 0 |
| NGLY1 | Q96IV0-2 | 0 | 0 | 0 | 0 | 0 |
| NHEJ1 | Q9H9Q4-2 | 76166.6 | 0 | 0 | 0 | 0 |
| NHLRC1 | Q6VVB1 | 0 | 0 | 0 | 0 | 0 |
| NHLRC2 | Q8NBF2 | 53758.188 | 0 | 0 | 0 | 108725.72 |
| NHLRC3 | Q5JS37-2 | 0 | 0 | 0 | 0 | 0 |
| NHP2 | Q9NX24 | 0 | 242249.27 | 0 | 0 | 0 |
| NHSL2 | Q5HYW2-2 | 0 | 0 | 0 | 0 | 0 |

| Gene | ID | s3_32 | s3_33 | s4_41 | s4_42 | s4_43 |
| --- | --- | --- | --- | --- | --- | --- |
| NIBAN1 | Q9BZQ8 | 291985.75 | 140038.1 | 335374.4 | 284704.25 | 334636.72 |
| NIBAN2 | Q96TA1-2 | 152908.42 | 304068.97 | 156898.97 | 0 | 142751.97 |
| NID1 | P14543 | 552155.5 | 451871.37 | 708184.057 | 783010.206 | 558356.24 |
| NID2 | Q14112-2 | 467688.15 | 933195.776 | 418219.865 | 357972.468 | 534165.16 |
| NID2 | Q14112 | 272548.56 | 488636.06 | 350771.2 | 317205 | 380997.6 |
| NIF3L1 | Q9GZT8-2 | 150384.84 | 0 | 149034.72 | 0 | 151722.1 |
| NIFK | Q9BYG3 | 40802.98 | 0 | 0 | 0 | 0 |
| NIP7 | Q9Y221 | 0 | 0 | 0 | 0 | 0 |
| NIPBL | Q6KC79-2 | 37687.133 | 32283.332 | 0 | 0 | 0 |
| NIPSNAP1 | Q9BPW8 | 257335.47 | 306354.62 | 0 | 0 | 189506.1 |
| NIPSNAP2 | O75323 | 0 | 0 | 0 | 0 | 0 |
| NIPSNAP3A | Q9UFN0 | 407708.66 | 160687.77 | 802214.9 | 566947.06 | 609900.56 |
| NIPSNAP3B | Q9BS92 | 71559.75 | 0 | 212001.03 | 0 | 151083.69 |
| NISCH | Q9Y2I1-3 | 0 | 0 | 0 | 0 | 0 |
| NIT1 | Q86X76-3 | 0 | 0 | 0 | 0 | 80892.5 |
| NIT2 | Q9NQR4 | 126362.98 | 0 | 152994.25 | 0 | 113488.13 |
| NKAPD1 | Q6ZUT1-2 | 0 | 0 | 0 | 0 | 0 |
| NKIRAS2 | Q9NYR9-2 | 0 | 0 | 0 | 0 | 0 |
| NKRF | O15226-2 | 0 | 0 | 0 | 0 | 0 |
| NLE1 | Q9NVX2 | 0 | 0 | 0 | 0 | 0 |
| NLN | Q9BYT8 | 93908.39 | 0 | 146967.28 | 0 | 88447.79 |
| NLRX1 | Q86UT6 | 18134.924 | 0 | 0 | 0 | 0 |
| NMD3 | Q96D46 | 0 | 0 | 0 | 0 | 0 |
| NME1 | P15531-2 | 0 | 210340.163 | 0 | 0 | 103075.31 |
| NME2 | P22392-2 | 102465.03 | 291635.73 | 0 | 0 | 209900.92 |
| NME4 | O00746-2 | 0 | 0 | 0 | 0 | 0 |
| NMNAT1 | Q9HAN9 | 0 | 0 | 0 | 0 | 0 |
| NMT1 | P30419-2 | 158680.48 | 0 | 145254.88 | 0 | 112513.08 |
| NMT2 | O60551 | 0 | 0 | 0 | 0 | 0 |
| NNMT | P40261 | 0 | 0 | 0 | 0 | 196614.67 |
| NNT | Q13423 | 248695.164 | 113156.71 | 219046.784 | 202040.74 | 117950.2 |
| NOB1 | Q9ULX3 | 0 | 0 | 0 | 0 | 0 |
| NOC3L | Q8WTT2 | 0 | 0 | 0 | 0 | 0 |
| NOC4L | Q9BVI4 | 0 | 0 | 0 | 0 | 0 |
| NOL10 | Q9BSC4-2 | 0 | 0 | 0 | 0 | 0 |
| NOL11 | Q9H8H0 | 0 | 0 | 0 | 0 | 0 |
| NOL3 | O60936-3 | 0 | 0 | 0 | 0 | 0 |
| NOL3 | O60936-1 | 0 | 0 | 0 | 0 | 0 |
| NOL6 | Q9H6R4-4 | 26533.229 | 25603.441 | 0 | 0 | 0 |
| NOL8 | Q76FK4-4 | 0 | 0 | 0 | 0 | 0 |
| NOL9 | Q5SY16 | 0 | 47461.062 | 54749.5 | 0 | 0 |
| NOLC1 | Q14978-2 | 115532.67 | 0 | 0 | 0 | 91403.7 |
| NOMO1 | Q15155 | 36669.65 | 76872.98 | 77214.84 | 67952.125 | 71621.73 |

| Gene | ID | s3_32 | s3_33 | s4_41 | s4_42 | s4_43 |
| --- | --- | --- | --- | --- | --- | --- |
| NOMO2 | Q5JPE7-2 | 169654.95 | 76872.98 | 214244.81 | 67952.125 | 182142.86 |
| NOMO3 | P69849 | 0 | 30210.412 | 0 | 0 | 0 |
| NONO | Q15233 | 590811.28 | 1937405.8 | 375620.644 | 523108.905 | 410660.67 |
| NOP10 | Q9NPE3 | 0 | 0 | 0 | 0 | 0 |
| NOP2 | P46087-2 | 0 | 0 | 0 | 0 | 0 |
| NOP53 | Q9NZM5 | 0 | 0 | 0 | 0 | 0 |
| NOP56 | O00567 | 256476.3 | 534160.995 | 346017.3 | 65633.03 | 346912.133 |
| NOP58 | Q9Y2X3 | 191224.66 | 783147.496 | 59968.727 | 61155.035 | 226327.746 |
| NOP9 | Q86U38 | 0 | 0 | 0 | 0 | 0 |
| NOS1 | P29475-5 | 0 | 0 | 0 | 0 | 0 |
| NOSIP | Q9Y314 | 0 | 0 | 0 | 0 | 0 |
| NOTCH2 | Q04721 | 0 | 0 | 0 | 0 | 0 |
| NOTCH3 | Q9UM47 | 0 | 0 | 0 | 0 | 0 |
| NPC1 | O15118-2 | 0 | 0 | 0 | 0 | 0 |
| NPC2 | P61916-2 | 177398.64 | 0 | 0 | 264224.5 | 107451.22 |
| NPEPL1 | Q8NDH3-2 | 0 | 0 | 0 | 0 | 0 |
| NPEPPS | P55786 | 405807.88 | 677338.06 | 537458.11 | 361295.1 | 573460.8 |
| NPL | Q9BXD5-2 | 0 | 0 | 0 | 0 | 0 |
| NPLOC4 | Q8TAT6-2 | 221507.88 | 358282.5 | 295535.25 | 378319.1 | 249557.95 |
| NPM1 | P06748-2 | 4509340.78 | 4866188.17 | 5456345.44 | 5271375 | 4035836 |
| NPM3 | O75607 | 140098.12 | 378017.8 | 110959.52 | 0 | 0 |
| NPR2 | P20594-2 | 0 | 0 | 0 | 0 | 0 |
| NPR3 | P17342-2 | 0 | 0 | 0 | 0 | 0 |
| NPTN | Q9Y639-1 | 0 | 0 | 0 | 0 | 0 |
| NQO2 | P16083 | 137590.53 | 0 | 0 | 0 | 0 |
| NR2F2 | P24468-2 | 0 | 0 | 0 | 0 | 0 |
| NR3C1 | P04150-10 | 0 | 0 | 0 | 0 | 0 |
| NRAP | Q86VF7-2 | 0 | 0 | 0 | 0 | 0 |
| NRAS | P01111 | 250771.3 | 0 | 315918.06 | 0 | 297300.47 |
| NRBP1 | Q9UHY1 | 399956.396 | 538284.27 | 444445.72 | 315195.28 | 266573.34 |
| NRDC | O43847-2 | 81946.75 | 0 | 0 | 0 | 0 |
| NRF1 | Q16656-2 | 0 | 0 | 0 | 0 | 0 |
| NRK | Q7Z2Y5 | 0 | 0 | 0 | 0 | 0 |
| NRM | Q8IXM6 | 33333.203 | 29591.945 | 0 | 57297.367 | 0 |
| NRP1 | O14786 | 116822.19 | 0 | 0 | 0 | 116541.45 |
| NRP2 | O60462-2 | 0 | 0 | 0 | 0 | 0 |
| NRXN1 | P58400-1 | 0 | 0 | 0 | 0 | 0 |
| NSA2 | O95478 | 0 | 44559.88 | 0 | 0 | 0 |
| NSD2 | O96028 | 0 | 0 | 0 | 0 | 0 |
| NSD3 | Q9BZ95-2 | 0 | 0 | 0 | 0 | 0 |
| NSDHL | Q15738 | 0 | 0 | 109239.81 | 0 | 0 |
| NSF | P46459 | 128783.414 | 0 | 163977.44 | 0 | 131177.12 |
| NSF | P46459-2 | 0 | 0 | 0 | 0 | 0 |

| Gene | ID | s3_32 | s3_33 | s4_41 | s4_42 | s4_43 |
| --- | --- | --- | --- | --- | --- | --- |
| NSFL1C | Q9UNZ2-5 | 464071.44 | 607015.7 | 279046.3 | 461249.12 | 352873.62 |
| NSMCE1 | Q8WV22 | 0 | 0 | 0 | 0 | 0 |
| NSMCE2 | Q96MF7 | 0 | 0 | 0 | 0 | 0 |
| NSMCE4A | Q9NXX6 | 0 | 0 | 0 | 0 | 0 |
| NSMCE4A | Q9NXX6-2 | 0 | 0 | 0 | 0 | 0 |
| NSRP1 | Q9H0G5 | 0 | 0 | 0 | 0 | 0 |
| NSUN2 | Q08J23-2 | 99554.13 | 254710.94 | 116397.27 | 144233.67 | 0 |
| NSUN6 | Q8TEA1 | 0 | 0 | 0 | 0 | 0 |
| NT5C | Q8TCD5 | 117957.67 | 0 | 104402.55 | 169508.28 | 129373.38 |
| NT5C1A | Q9BXI3 | 0 | 0 | 0 | 0 | 0 |
| NT5C2 | P49902 | 171196.27 | 0 | 289795.22 | 199770.97 | 237362.1 |
| NT5C3A | Q9H0P0-1 | 0 | 0 | 0 | 0 | 0 |
| NT5C3B | Q969T7-2 | 0 | 0 | 0 | 0 | 0 |
| NT5DC1 | Q5TFE4 | 0 | 0 | 0 | 0 | 94504.56 |
| NT5DC2 | Q9H857-2 | 0 | 0 | 0 | 0 | 0 |
| NT5DC3 | Q86UY8-2 | 0 | 0 | 0 | 0 | 0 |
| NT5E | P21589 | 244124.2 | 0 | 262416.5 | 0 | 265528.6 |
| NTAN1 | Q96AB6 | 0 | 0 | 0 | 0 | 0 |
| NTHL1 | P78549-2 | 0 | 0 | 0 | 0 | 0 |
| NTM | Q9P121-2 | 0 | 0 | 0 | 0 | 0 |
| NTMT1 | Q9BV86 | 98268.79 | 0 | 134245.16 | 0 | 116470.164 |
| NTPCR | Q9BSD7 | 0 | 0 | 0 | 0 | 0 |
| NUAK1 | O60285 | 0 | 0 | 0 | 0 | 0 |
| NUB1 | Q9Y5A7-2 | 0 | 0 | 0 | 0 | 0 |
| NUBP1 | P53384-2 | 0 | 0 | 0 | 0 | 0 |
| NUBP2 | Q9Y5Y2 | 123600.55 | 0 | 121317.62 | 0 | 142491.89 |
| NUBPL | Q8TB37 | 0 | 0 | 149625.72 | 801135.5 | 1002161.44 |
| NUCB1 | Q02818 | 415363.56 | 820140.2 | 543025.8 | 639310.1 | 435463.2 |
| NUCB2 | P80303-2 | 0 | 382874.84 | 0 | 0 | 440260.16 |
| NUCKS1 | Q9H1E3 | 0 | 0 | 62414.184 | 291204.72 | 26459.926 |
| NUDC | Q9Y266 | 0 | 0 | 0 | 0 | 848292.5 |
| NUDCD1 | Q96RS6 | 92780.4 | 0 | 0 | 0 | 117979.84 |
| NUDCD1 | Q96RS6-2 | 0 | 0 | 0 | 0 | 0 |
| NUDCD2 | Q8WVJ2 | 0 | 0 | 0 | 0 | 0 |
| NUDCD3 | Q8IVD9 | 0 | 0 | 0 | 0 | 0 |
| NUDT1 | P36639-2 | 0 | 0 | 0 | 0 | 0 |
| NUDT16 | Q96DE0 | 84688.37 | 0 | 193312.45 | 0 | 137549.16 |
| NUDT16L1 | Q9BRJ7 | 0 | 0 | 0 | 0 | 0 |
| NUDT2 | P50583 | 0 | 0 | 0 | 0 | 0 |
| NUDT21 | O43809 | 97158.99 | 515838.44 | 95590.03 | 76108.94 | 323237.82 |
| NUDT3 | O95989 | 0 | 0 | 0 | 0 | 64259.7 |
| NUDT4 | Q9NZJ9 | 0 | 0 | 0 | 0 | 0 |
| NUDT4B | A0A024RBG1 | 0 | 0 | 0 | 0 | 0 |

| Gene | ID | s3_32 | s3_33 | s4_41 | s4_42 | s4_43 |
|---|---|---|---|---|---|---|
| NUDT5 | Q9UKK9 | 220151.95 | 328055.22 | 177733.4 | 0 | 214055.22 |
| NUDT9 | Q9BW91-2 | 0 | 0 | 0 | 0 | 0 |
| NUFIP2 | Q7Z417 | 0 | 0 | 0 | 0 | 0 |
| NUMA1 | Q14980 | 452697.99 | 723312.6 | 370365.372 | 129403.29 | 326185.32 |
| NUMA1 | Q14980-2 | 449540.95 | 720060 | 369135.422 | 130937.97 | 325985.27 |
| NUMBL | Q9Y6R0 | 0 | 0 | 0 | 0 | 0 |
| NUP107 | P57740-2 | 0 | 0 | 0 | 0 | 0 |
| NUP107 | P57740 | 51508.76 | 51274.074 | 40934.695 | 0 | 0 |
| NUP133 | Q8WUM0 | 88989.555 | 94002.301 | 58937.89 | 67010.42 | 68675.43 |
| NUP153 | P49790-3 | 0 | 0 | 0 | 0 | 0 |
| NUP153 | P49790 | 75355.7 | 60143.14 | 53725.348 | 56715.86 | 59794.48 |
| NUP153 | P49790-2 | 0 | 0 | 0 | 0 | 0 |
| NUP155 | O75694 | 47341.76 | 48686.734 | 36374.484 | 42587.766 | 0 |
| NUP160 | Q12769 | 45659.168 | 42618.273 | 42818.688 | 27962.79 | 0 |
| NUP188 | Q5SRE5-2 | 40049.11 | 34378.94 | 36031.445 | 0 | 0 |
| NUP205 | Q92621 | 81767.49 | 79640.36 | 89228.42 | 87483.22 | 0 |
| NUP210 | Q8TEM1 | 40771.07 | 30623.244 | 99171.67 | 47041.71 | 96222.891 |
| NUP214 | P35658-2 | 69474.59 | 85397.899 | 53273.895 | 56350.844 | 74133.09 |
| NUP35 | Q8NFH5-2 | 0 | 137182.14 | 0 | 0 | 0 |
| NUP35 | Q8NFH5 | 0 | 0 | 0 | 0 | 0 |
| NUP37 | Q8NFH4 | 0 | 71521.92 | 0 | 0 | 0 |
| NUP42 | O15504 | 0 | 55510.6 | 0 | 0 | 0 |
| NUP43 | Q8NFH3 | 0 | 0 | 0 | 0 | 0 |
| NUP50 | Q9UKX7-2 | 0 | 0 | 0 | 0 | 0 |
| NUP54 | Q7Z3B4-2 | 0 | 0 | 0 | 0 | 0 |
| NUP54 | Q7Z3B4-3 | 82379.375 | 79898.71 | 56563.21 | 0 | 47975.926 |
| NUP58 | Q9BVL2-2 | 64544.8 | 83591.92 | 53516.117 | 55335.973 | 59213.27 |
| NUP62 | P37198 | 88590.836 | 111891.36 | 62481.715 | 63819.22 | 74018.66 |
| NUP85 | Q9BW27 | 48529.1 | 39517.95 | 32141.06 | 0 | 0 |
| NUP88 | Q99567 | 0 | 56345.387 | 0 | 0 | 0 |
| NUP93 | Q8N1F7 | 371683.92 | 168538.52 | 195988.13 | 109699.346 | 345440.035 |
| NUP98 | P52948-2 | 0 | 0 | 0 | 0 | 0 |
| NUP98 | P52948-5 | 105994.448 | 97977.578 | 55433.42 | 52176.62 | 56780.508 |
| NUTF2 | P61970 | 693224.94 | 1239454.5 | 1295320.5 | 1139497.8 | 498367.62 |
| NVL | O15381-2 | 0 | 0 | 0 | 0 | 0 |
| NXF1 | Q9UBU9 | 87538.37 | 242840.444 | 52147.62 | 0 | 145965.684 |
| NXN | Q6DKJ4 | 149073.48 | 0 | 184712.73 | 0 | 162167.77 |
| NXT1 | Q9UKK6 | 0 | 0 | 0 | 0 | 0 |
| NYNRIN | Q9P2P1 | 0 | 0 | 0 | 0 | 0 |
| OAT | P04181 | 170022.38 | 0 | 196903.75 | 215887.34 | 223323.11 |
| OAT | P04181-2 | 0 | 0 | 0 | 0 | 0 |
| OBSCN | Q5VST9-3 | 295046.894 | 109898.02 | 504783.55 | 291121.83 | 387308.805 |
| OBSCN | Q5VST9-6 | 303896.211 | 111880.044 | 518159.83 | 297381.86 | 396772.89 |

| Gene | ID | s3_32 | s3_33 | s4_41 | s4_42 | s4_43 |
|---|---|---|---|---|---|---|
| OBSCN | Q5VST9-2 | 190597.204 | 110966.68 | 252375.93 | 296644.41 | 243919.11 |
| OBSL1 | O75147-1 | 0 | 0 | 0 | 0 | 0 |
| OBSL1 | O75147 | 76289.11 | 68825.43 | 125584.18 | 89505.71 | 113942.77 |
| OCIAD1 | Q9NX40 | 99657.52 | 87203.836 | 61718.277 | 57403.598 | 52747.848 |
| OCIAD1 | Q9NX40-2 | 0 | 0 | 0 | 0 | 0 |
| OCIAD2 | Q56VL3 | 0 | 0 | 0 | 0 | 0 |
| ODF2 | Q5BJF6-2 | 0 | 0 | 0 | 0 | 0 |
| ODR4 | Q5SWX8-4 | 0 | 0 | 0 | 0 | 0 |
| OGA | O60502 | 81917.3 | 0 | 94447.5 | 0 | 95663.37 |
| OGA | O60502-4 | 0 | 0 | 0 | 0 | 0 |
| OGDH | Q02218 | 312489.03 | 401814.777 | 331201.864 | 187267.8 | 279699.03 |
| OGFOD1 | Q8N543-2 | 0 | 0 | 0 | 0 | 0 |
| OGFOD3 | Q6PK18-2 | 0 | 0 | 0 | 0 | 0 |
| OGFR | Q9NZT2-2 | 0 | 0 | 0 | 0 | 0 |
| OGN | P20774 | 1689407.75 | 1431378.51 | 1834386.99 | 1802541.68 | 2686872.84 |
| OGT | O15294 | 66331.43 | 50077.69 | 0 | 0 | 0 |
| OLA1 | Q9NTK5 | 414375.53 | 511450.1 | 557443.7 | 761767.75 | 396534.94 |
| OLA1 | Q9NTK5-3 | 0 | 0 | 0 | 0 | 0 |
| OLFM4 | Q6UX06 | 0 | 0 | 0 | 0 | 0 |
| OLFML1 | Q6UWY5 | 0 | 0 | 0 | 0 | 0 |
| OLFML3 | Q9NRN5-2 | 112209.01 | 363562.863 | 101514.44 | 127109.18 | 159435.28 |
| OMA1 | Q96E52 | 0 | 0 | 0 | 0 | 0 |
| OMD | Q99983 | 0 | 0 | 0 | 0 | 0 |
| OPA1 | O60313-10 | 54490.355 | 54567.484 | 79879.31 | 0 | 95567.44 |
| OPLAH | O14841 | 0 | 0 | 0 | 0 | 0 |
| OPTN | Q96CV9-2 | 0 | 0 | 0 | 0 | 0 |
| OR52P1P | Q8NH57 | 0 | 0 | 0 | 0 | 0 |
| ORC2 | Q13416 | 0 | 0 | 0 | 0 | 0 |
| ORC4 | O43929-2 | 0 | 0 | 0 | 0 | 0 |
| ORM1 | P02763 | 0 | 0 | 0 | 0 | 0 |
| ORM2 | P19652 | 0 | 0 | 0 | 0 | 0 |
| ORMDL1 | Q9P0S3 | 0 | 0 | 0 | 0 | 0 |
| ORMDL2 | Q53FV1 | 0 | 0 | 0 | 0 | 0 |
| ORMDL3 | Q8N138-4 | 0 | 24009.92 | 0 | 0 | 0 |
| OS9 | Q13438-2 | 0 | 56546.098 | 0 | 0 | 0 |
| OSBP | P22059 | 0 | 0 | 0 | 0 | 80084.82 |
| OSBPL11 | Q9BXB4 | 0 | 0 | 0 | 0 | 0 |
| OSBPL1A | Q9BXW6 | 0 | 0 | 151459.16 | 0 | 131709.02 |
| OSBPL6 | Q9BZF3-2 | 0 | 0 | 0 | 0 | 0 |
| OSBPL8 | Q9BZF1-2 | 0 | 0 | 0 | 0 | 0 |
| OSBPL9 | Q96SU4-2 | 0 | 0 | 0 | 0 | 0 |
| OSGEP | Q9NPF4 | 0 | 0 | 0 | 0 | 0 |
| OSMR | Q99650 | 0 | 0 | 0 | 0 | 0 |

| Gene | ID | s3_32 | s3_33 | s4_41 | s4_42 | s4_43 |
|---|---|---|---|---|---|---|
| OSR1 | Q8TAX0 | 0 | 0 | 0 | 0 | 0 |
| OST4 | P0C6T2 | 0 | 0 | 0 | 0 | 0 |
| OSTC | Q9NRP0-2 | 0 | 0 | 0 | 0 | 0 |
| OSTF1 | Q92882 | 0 | 0 | 0 | 0 | 0 |
| OTOG | Q6ZRI0 | 0 | 0 | 0 | 0 | 0 |
| OTUB1 | Q96FW1 | 178757.02 | 218088.72 | 235219.95 | 322364.22 | 170521.47 |
| OTUD4 | Q01804 | 0 | 0 | 0 | 0 | 0 |
| OTUD4 | Q01804-3 | 0 | 0 | 56792.95 | 70344.79 | 67306.625 |
| OTUD6B | Q8N6M0-2 | 0 | 0 | 0 | 0 | 0 |
| OTUD7B | Q6GQQ9-2 | 0 | 0 | 0 | 0 | 0 |
| OTULIN | Q96BN8 | 0 | 0 | 0 | 0 | 0 |
| OXCT1 | P55809 | 176686.25 | 306754.03 | 193969.75 | 224083.1 | 214029.78 |
| OXR1 | Q8N573-2 | 0 | 0 | 0 | 0 | 0 |
| OXSM | Q9NWU1 | 0 | 0 | 0 | 0 | 0 |
| OXSR1 | O95747 | 212792.08 | 101188.88 | 301013.3 | 512995.3 | 271850.5 |
| P3H1 | Q32P28 | 260814.264 | 577356.44 | 84670.9 | 101553.3 | 386002.674 |
| P3H1 | Q32P28-3 | 0 | 0 | 0 | 0 | 0 |
| P3H2 | Q8IVL5-2 | 0 | 0 | 0 | 0 | 0 |
| P3H3 | Q8IVL6 | 143315.03 | 355990.14 | 0 | 0 | 192193.52 |
| P3H4 | Q92791 | 0 | 0 | 0 | 0 | 0 |
| P4HA1 | P13674 | 515108.34 | 1179279.46 | 262328.94 | 464272.7 | 445344.53 |
| P4HA1 | P13674-2 | 0 | 0 | 0 | 0 | 0 |
| P4HA2 | O15460-2 | 156572.12 | 199455.56 | 0 | 0 | 170685.92 |
| P4HB | P07237 | 1227700.58 | 2474731.355 | 1233949.01 | 1113353.705 | 1083334.34 |
| PA2G4 | Q9UQ80 | 613564.94 | 1348076.9 | 373517.47 | 528352.1 | 467484.16 |
| PABPC1 | P11940 | 542258.7 | 1634867.94 | 326552.336 | 304081.94 | 477804.2 |
| PABPC4 | Q13310-2 | 498963.913 | 1192263.13 | 400033.88 | 418006.94 | 559345.475 |
| PABPN1 | Q86U42-2 | 350841.28 | 679782 | 241770.44 | 391114.1 | 270407.6 |
| PACS1 | Q6VY07-2 | 0 | 0 | 0 | 0 | 0 |
| PACS2 | Q86VP3-2 | 0 | 0 | 0 | 0 | 0 |
| PACSIN2 | Q9UNF0-2 | 67406.805 | 0 | 0 | 0 | 0 |
| PACSIN3 | Q9UKS6 | 164807.58 | 0 | 962329.98 | 993013.734 | 284579.94 |
| PADI2 | Q9Y2J8 | 224521.06 | 0 | 475272.123 | 533204.56 | 460804.84 |
| PADI4 | Q9UM07 | 0 | 0 | 0 | 0 | 0 |
| PAEP | P09466-2 | 629801.96 | 53734.383 | 186157.25 | 0 | 137915.6 |
| PAF1 | Q8N7H5-3 | 0 | 0 | 0 | 0 | 0 |
| PAFAH1B1 | P43034 | 110646.78 | 302027.38 | 103761.39 | 224988.86 | 126422.43 |
| PAFAH1B2 | P68402 | 958311.56 | 721593.2 | 1068540.6 | 0 | 758814.25 |
| PAFAH1B3 | Q15102 | 0 | 565528.1 | 0 | 0 | 103921 |
| PAICS | P22234 | 323084.75 | 535878.13 | 391367.25 | 93724.586 | 308057.14 |
| PAICS | P22234-2 | 0 | 0 | 0 | 0 | 0 |
| PAIP1 | Q9H074-2 | 116035.23 | 0 | 82183.54 | 0 | 277438.5 |
| PAIP1 | Q9H074 | 0 | 0 | 0 | 0 | 0 |

| Gene | ID | s3_32 | s3_33 | s4_41 | s4_42 | s4_43 |
| --- | --- | --- | --- | --- | --- | --- |
| PAK1 | Q13153-2 | 148230.08 | 551402.2 | 237564.61 | 373632.44 | 160617.27 |
| PAK1IP1 | Q9NWT1 | 122897.766 | 0 | 0 | 0 | 0 |
| PAK2 | Q13177 | 274329.44 | 818487 | 299799.16 | 517742.16 | 291972.7 |
| PALD1 | Q9ULE6 | 0 | 0 | 0 | 0 | 0 |
| PALLD | Q8WX93-3 | 87129.24 | 0 | 0 | 0 | 105298.586 |
| PALLD | Q8WX93 | 58909.992 | 74490.84 | 59210.613 | 83370.19 | 75912.65 |
| PALLD | Q8WX93-9 | 61000.254 | 65216.633 | 48832.008 | 69344.49 | 58242.176 |
| PALM | O75781-2 | 0 | 188871.67 | 33438.586 | 0 | 0 |
| PALM2 | Q8IXS6-2 | 150380.62 | 48866.66 | 214542.53 | 467220.39 | 165489.04 |
| PALMD | Q9NP74-2 | 93382.94 | 0 | 113605.29 | 226607.14 | 37602.11 |
| PAN2 | Q504Q3-2 | 0 | 0 | 0 | 0 | 0 |
| PANK2 | Q9BZ23-3 | 0 | 0 | 0 | 0 | 0 |
| PANK4 | Q9NVE7 | 0 | 0 | 0 | 0 | 78340.88 |
| PANX1 | Q96RD7-2 | 0 | 0 | 0 | 0 | 0 |
| PANX3 | Q96QZ0 | 0 | 29427.42 | 0 | 0 | 0 |
| PAPOLA | P51003 | 102800.87 | 0 | 0 | 0 | 68050.18 |
| PAPSS1 | O43252 | 197568.69 | 548707.445 | 223005.86 | 0 | 150649.39 |
| PAPSS2 | O95340-2 | 0 | 523452.85 | 0 | 0 | 0 |
| PARD3 | Q8TEW0-2 | 0 | 0 | 0 | 0 | 0 |
| PARK7 | Q99497 | 2362254.8 | 3558778.5 | 2971131 | 4428817 | 2622097.5 |
| PARL | Q9H300-2 | 0 | 0 | 0 | 0 | 0 |
| PARN | O95453-2 | 0 | 0 | 0 | 0 | 0 |
| PARP1 | P09874 | 402498.97 | 626086.06 | 350523.5 | 518846.12 | 449607.2 |
| PARP2 | Q9UGN5-2 | 0 | 0 | 0 | 0 | 0 |
| PARS2 | Q7L3T8 | 0 | 0 | 0 | 0 | 0 |
| PARVA | Q9NVD7 | 37564.23 | 307413.66 | 0 | 0 | 122415.42 |
| PATZ1 | Q9HBE1-2 | 0 | 0 | 0 | 0 | 0 |
| PAXBP1 | Q9Y5B6-2 | 0 | 0 | 0 | 0 | 0 |
| PAXX | Q9BUH6 | 0 | 0 | 0 | 0 | 0 |
| PBDC1 | Q9BVG4 | 191452.7 | 211703.45 | 206729 | 241675.86 | 124794.48 |
| PBRM1 | Q86U86-2 | 0 | 48084.92 | 0 | 0 | 0 |
| PBX1 | P40424-2 | 0 | 0 | 0 | 0 | 0 |
| PBX2 | P40425 | 0 | 0 | 0 | 0 | 0 |
| PBXIP1 | Q96AQ6 | 278992.55 | 0 | 522247.661 | 600126.39 | 312801.546 |
| PC | P11498 | 0 | 0 | 0 | 0 | 0 |
| PCBD1 | P61457 | 38173.688 | 0 | 0 | 0 | 80029.03 |
| PCBD2 | Q9H0N5 | 0 | 0 | 0 | 0 | 0 |
| PCBP1 | Q15365 | 593645.85 | 1021220.686 | 890142.617 | 872375.85 | 900019.125 |
| PCBP2 | Q15366-2 | 283848.94 | 744834.8 | 454049.66 | 426114.88 | 407007.84 |
| PCBP2 | Q15366-3 | 374708.3 | 843470.25 | 531056.08 | 486422.98 | 486767.504 |
| PCBP3 | P57721-4 | 239585.39 | 552390.835 | 387483.11 | 347492.25 | 332612.363 |
| PCBP3 | P57721-2 | 0 | 0 | 0 | 0 | 0 |
| PCBP4 | P57723 | 0 | 0 | 0 | 0 | 0 |

| Gene | ID | s3_32 | s3_33 | s4_41 | s4_42 | s4_43 |
| --- | --- | --- | --- | --- | --- | --- |
| PCCA | P05165-2 | 0 | 0 | 0 | 0 | 77035.54 |
| PCCB | P05166 | 162154.11 | 0 | 164424 | 62417.4 | 137918.08 |
| PCCB | P05166-2 | 0 | 0 | 0 | 0 | 0 |
| PCDH11X | Q9BZA7-6 | 0 | 0 | 0 | 0 | 0 |
| PCDH7 | O60245-2 | 0 | 0 | 0 | 0 | 0 |
| PCDHGA2 | Q9Y5H1 | 0 | 0 | 0 | 0 | 0 |
| PCDHGC3 | Q9UN70 | 0 | 0 | 0 | 0 | 0 |
| PCDHGC3 | Q9UN70-2 | 0 | 0 | 0 | 0 | 0 |
| PCF11 | O94913 | 0 | 0 | 0 | 0 | 0 |
| PCID2 | Q5JVF3-3 | 0 | 0 | 0 | 0 | 0 |
| PCID2 | Q5JVF3-2 | 0 | 0 | 0 | 0 | 0 |
| PCIF1 | Q9H4Z3 | 0 | 0 | 0 | 0 | 0 |
| PCK2 | Q16822-3 | 0 | 0 | 0 | 0 | 0 |
| PCM1 | Q15154-5 | 0 | 33602.45 | 0 | 45564.88 | 0 |
| PCMT1 | P22061-2 | 492562.085 | 916120.98 | 592466.4 | 971045.1 | 528037.85 |
| PCNA | P12004 | 675227.44 | 794361.94 | 433976.9 | 378255.5 | 436106.1 |
| PCNP | Q8WW12 | 0 | 0 | 0 | 0 | 0 |
| PCNP | Q8WW12-2 | 0 | 0 | 0 | 0 | 0 |
| PCNT | O95613-2 | 0 | 0 | 0 | 0 | 0 |
| PCNX2 | A6NKB5 | 0 | 0 | 0 | 0 | 0 |
| PCNX3 | Q9H6A9 | 0 | 0 | 0 | 0 | 0 |
| PCOLCE | Q15113 | 373391.03 | 700884 | 382376.88 | 361808.22 | 383981.66 |
| PCYOX1 | Q9UHG3 | 297408 | 469272.75 | 320180.88 | 343639.34 | 276707.25 |
| PCYOX1L | Q8NBM8 | 0 | 0 | 0 | 0 | 0 |
| PCYT1A | P49585 | 136601.81 | 356415.2 | 126056.58 | 0 | 93729.41 |
| PCYT2 | Q99447-3 | 56563.57 | 0 | 0 | 0 | 0 |
| PDAP1 | Q13442 | 0 | 0 | 0 | 0 | 0 |
| PDCD10 | Q9BUL8 | 0 | 0 | 0 | 0 | 0 |
| PDCD11 | Q14690 | 134332.5 | 0 | 0 | 0 | 0 |
| PDCD4 | Q53EL6-2 | 486971.1 | 1012815.4 | 363305.56 | 0 | 465844.12 |
| PDCD5 | O14737 | 0 | 0 | 0 | 0 | 0 |
| PDCD6 | O75340 | 255155.16 | 0 | 0 | 0 | 163073.36 |
| PDCD6 | O75340-2 | 0 | 32565.688 | 0 | 0 | 86066.87 |
| PDCD6IP | Q8WUM4-2 | 283958.107 | 287618.595 | 429609.84 | 356570.48 | 476658.18 |
| PDCL3 | Q9H2J4 | 108657.87 | 0 | 0 | 0 | 78104.61 |
| PDE12 | Q6L8Q7-2 | 113551.49 | 0 | 0 | 0 | 0 |
| PDE6D | O43924 | 0 | 0 | 0 | 0 | 0 |
| PDF | Q9HBH1 | 0 | 50925.848 | 0 | 0 | 0 |
| PDGFRA | P16234 | 0 | 0 | 0 | 0 | 0 |
| PDGFRB | P09619 | 0 | 0 | 0 | 0 | 0 |
| PDHA1 | P08559-4 | 447847.44 | 458164.827 | 709286.245 | 675892.44 | 575731.588 |
| PDHA1 | P08559-2 | 0 | 0 | 0 | 0 | 0 |
| PDHB | P11177-2 | 258316.36 | 1534701.9 | 553983.75 | 788202.3 | 241917 |

| Gene | ID | s3_32 | s3_33 | s4_41 | s4_42 | s4_43 |
|---|---|---|---|---|---|---|
| PDHX | O00330-3 | 0 | 0 | 0 | 0 | 0 |
| PDHX | O00330-2 | 0 | 0 | 0 | 0 | 0 |
| PDIA3 | P30101 | 2756209 | 4083133.484 | 2557015.505 | 2646574.2 | 2937429.886 |
| PDIA4 | P13667 | 1293098.1 | 2807252.55 | 1156816.6 | 1174657.4 | 844131.94 |
| PDIA5 | Q14554 | 0 | 268759.5 | 317103.47 | 0 | 255106.1 |
| PDIA6 | Q15084-2 | 1190572.5 | 1877540.09 | 1165604.902 | 843392.6 | 748073.5 |
| PDK1 | Q15118-2 | 0 | 0 | 0 | 0 | 0 |
| PDK2 | Q15119-2 | 0 | 0 | 0 | 0 | 0 |
| PDK4 | Q16654 | 0 | 0 | 0 | 0 | 0 |
| PDLIM1 | O00151 | 162940.45 | 0 | 179062.77 | 0 | 149694.12 |
| PDLIM2 | Q96JY6-5 | 0 | 0 | 0 | 0 | 0 |
| PDLIM3 | Q53GG5 | 955173.975 | 871513.18 | 2004240.56 | 2996701.29 | 2454527.19 |
| PDLIM3 | Q53GG5-2 | 960053.97 | 856158.82 | 2012855.9 | 3204881.86 | 2502237.65 |
| PDLIM4 | P50479 | 0 | 68808.9 | 28376.363 | 0 | 0 |
| PDLIM5 | Q96HC4 | 757985.15 | 539784.12 | 1576260.48 | 2770920.4 | 2014464.67 |
| PDLIM5 | Q96HC4-2 | 852506.26 | 1091791.52 | 1668579.79 | 3386428.91 | 2019381.98 |
| PDLIM5 | Q96HC4-3 | 796157.33 | 520998.48 | 1591933.28 | 2800470.4 | 2035662.97 |
| PDLIM5 | Q96HC4-4 | 821444.91 | 1140163.64 | 1621429.4 | 3311278.92 | 2019381.98 |
| PDLIM5 | Q96HC4-6 | 283584.66 | 158192.89 | 373503.3 | 504026.12 | 389155.78 |
| PDLIM7 | Q9NR12-2 | 0 | 0 | 0 | 0 | 0 |
| PDLIM7 | Q9NR12-6 | 0 | 0 | 0 | 0 | 0 |
| PDLIM7 | Q9NR12-4 | 0 | 0 | 0 | 0 | 0 |
| PDP1 | Q9P0J1-2 | 0 | 0 | 0 | 0 | 0 |
| PDPK1 | O15530-2 | 0 | 0 | 0 | 0 | 0 |
| PDPR | Q8NCN5 | 148564.2 | 0 | 0 | 0 | 105438.414 |
| PDRG1 | Q9NUG6 | 0 | 0 | 0 | 0 | 0 |
| PDS5A | Q29RF7 | 62098.438 | 0 | 0 | 0 | 0 |
| PDS5B | Q9NTI5 | 95780.13 | 0 | 102197.45 | 0 | 0 |
| PDS5B | Q9NTI5-2 | 0 | 29067.926 | 0 | 0 | 0 |
| PDXDC1 | Q6P996-3 | 0 | 53129.383 | 0 | 0 | 0 |
| PDXDC2P | Q6P474 | 0 | 0 | 0 | 0 | 0 |
| PDXK | O00764 | 261327.69 | 414832.34 | 287172.34 | 0 | 243496.4 |
| PDXK | O00764-2 | 0 | 0 | 0 | 0 | 0 |
| PDXP | Q96GD0 | 0 | 0 | 0 | 0 | 0 |
| PDZRN3 | Q9UPQ7 | 0 | 0 | 0 | 58037.45 | 87100.5 |
| PEA15 | Q15121 | 94800.42 | 245030.55 | 173499.83 | 198583.94 | 94982.11 |
| PEA15 | Q15121-2 | 0 | 0 | 0 | 0 | 0 |
| PEBP1 | P30086 | 619626.44 | 6744655.5 | 732486.1 | 1724938.5 | 618646.5 |
| PECAM1 | P16284-2 | 161376.39 | 0 | 184527.53 | 0 | 163097.89 |
| PEF1 | Q9UBV8 | 141842.89 | 81542.12 | 0 | 0 | 156702.56 |
| PEG10 | Q86TG7 | 0 | 42086.906 | 0 | 0 | 0 |
| PEG3 | Q9GZU2-2 | 0 | 0 | 0 | 0 | 0 |
| PELO | Q9BRX2 | 0 | 0 | 0 | 0 | 0 |

| Gene | ID | s3_32 | s3_33 | s4_41 | s4_42 | s4_43 |
| --- | --- | --- | --- | --- | --- | --- |
| PELP1 | Q8IZL8 | 151294.33 | 47143.945 | 48223.605 | 73689.46 | 0 |
| PEPD | P12955-3 | 95551.87 | 263360.5 | 0 | 0 | 119716.63 |
| PERM1 | Q5SV97 | 0 | 0 | 0 | 0 | 0 |
| PERM1 | Q5SV97-3 | 0 | 0 | 0 | 0 | 0 |
| PERP | Q96FX8 | 0 | 0 | 0 | 0 | 0 |
| PES1 | O00541 | 0 | 0 | 0 | 0 | 0 |
| PET117 | Q6UWS5 | 0 | 0 | 0 | 0 | 0 |
| PEX11B | O96011-2 | 0 | 0 | 0 | 0 | 0 |
| PEX19 | P40855 | 0 | 0 | 0 | 0 | 0 |
| PEX5 | P50542-3 | 0 | 0 | 0 | 0 | 0 |
| PFAS | O15067 | 331364.44 | 206981.7 | 233509.92 | 0 | 206881.75 |
| PFDN1 | O60925 | 0 | 0 | 0 | 0 | 0 |
| PFDN2 | Q9UHV9 | 282245.88 | 0 | 299715.44 | 0 | 178766.06 |
| PFDN4 | Q9NQP4 | 87168.19 | 206071.1 | 110921.23 | 249243.61 | 121851.72 |
| PFDN5 | Q99471 | 0 | 0 | 0 | 448781.6 | 0 |
| PFDN6 | O15212 | 0 | 0 | 0 | 0 | 0 |
| PFKFB1 | P16118-2 | 0 | 0 | 0 | 0 | 0 |
| PFKL | P17858 | 92390.17 | 249330.25 | 165529.08 | 133806.11 | 192550.05 |
| PFKM | P08237-3 | 527194.4 | 683981.1 | 933421 | 1135745.2 | 681996.44 |
| PFKM | P08237-2 | 0 | 40705.71 | 63112.465 | 43630.906 | 50482.53 |
| PFKP | Q01813 | 60730.504 | 0 | 130510.125 | 0 | 140375.58 |
| PFN1 | P07737 | 7701378.695 | 5265633.81 | 7867009.8 | 7234530.48 | 6644418.47 |
| PFN2 | P35080 | 261235 | 706489.25 | 251485.39 | 440826.12 | 411719.03 |
| PFN2 | P35080-2 | 318277.927 | 722994.758 | 304412.796 | 486815.568 | 444347.272 |
| PGAM1 | P18669 | 973780.1 | 4112137 | 1539950.2 | 775067.4 | 542628.9 |
| PGAM2 | P15259 | 234139.66 | 2451388.5 | 798070.4 | 730296.5 | 1302197.8 |
| PGAM5 | Q96HS1 | 0 | 0 | 0 | 0 | 0 |
| PGAM5 | Q96HS1-2 | 0 | 0 | 0 | 0 | 0 |
| PGAP1 | Q75T13-2 | 0 | 0 | 0 | 0 | 0 |
| PGAP1 | Q75T13 | 29991.867 | 36220.508 | 0 | 0 | 0 |
| PGD | P52209-2 | 1111683.9 | 550735.7 | 868272.8 | 406811.47 | 912556.8 |
| PGK1 | P00558 | 2679947.19 | 8677895.99 | 4265335.473 | 6125236 | 3037422.696 |
| PGK1 | P00558-2 | 0 | 0 | 0 | 0 | 0 |
| PGK2 | P07205 | 293484.97 | 2122653 | 631621.2 | 1466615.6 | 537341.06 |
| PGLS | O95336 | 607468.1 | 343176.03 | 729067.56 | 0 | 773268.1 |
| PGLYRP2 | Q96PD5-2 | 0 | 0 | 0 | 0 | 0 |
| PGM1 | P36871 | 345264.3 | 557884.5 | 465646.94 | 434025.53 | 471458.75 |
| PGM1 | P36871-2 | 339158.34 | 557861.2 | 458044.3 | 434559.3 | 444432.78 |
| PGM2 | Q96G03 | 205300.34 | 0 | 198176.34 | 0 | 164510.44 |
| PGM3 | O95394-4 | 165232.89 | 179232.78 | 167428.94 | 0 | 172459.03 |
| PGM3 | O95394-3 | 0 | 0 | 0 | 0 | 0 |
| PGM5 | Q15124 | 115249.27 | 0 | 131605.28 | 42304.137 | 151507.1 |
| PGM5 | Q15124-2 | 0 | 0 | 0 | 0 | 0 |

| Gene | ID | s3_32 | s3_33 | s4_41 | s4_42 | s4_43 |
|---|---|---|---|---|---|---|
| PGP | A6NDG6 | 85999.42 | 0 | 136268.2 | 0 | 124881.82 |
| PGPEP1 | Q9NXJ5 | 0 | 0 | 0 | 0 | 0 |
| PGRMC1 | O00264 | 0 | 1329701.5 | 0 | 0 | 0 |
| PGRMC2 | O15173-2 | 0 | 0 | 0 | 0 | 38867.16 |
| PHACTR4 | Q8IZ21-2 | 0 | 0 | 0 | 0 | 0 |
| PHAX | Q9H814 | 0 | 0 | 0 | 0 | 0 |
| PHB | P35232 | 361845.747 | 566329.46 | 412358.614 | 260557.752 | 347590 |
| PHB2 | Q99623 | 270689.815 | 345464.802 | 257061.056 | 237062.453 | 222417.97 |
| PHC1 | P78364 | 0 | 0 | 0 | 0 | 0 |
| PHC2 | Q8IXK0-2 | 0 | 0 | 0 | 0 | 0 |
| PHF10 | Q8WUB8-2 | 63171.242 | 38589.598 | 0 | 0 | 0 |
| PHF14 | O94880 | 0 | 37881.223 | 0 | 0 | 0 |
| PHF2 | O75151 | 0 | 0 | 0 | 0 | 0 |
| PHF20L1 | A8MW92-2 | 0 | 0 | 0 | 0 | 0 |
| PHF21A | Q96BD5-2 | 0 | 0 | 0 | 0 | 0 |
| PHF23 | Q9BUL5-4 | 0 | 0 | 0 | 0 | 0 |
| PHF3 | Q92576-2 | 0 | 0 | 0 | 0 | 0 |
| PHF5A | Q7RTV0 | 0 | 0 | 0 | 0 | 0 |
| PHF6 | Q8IWS0-3 | 0 | 0 | 0 | 0 | 0 |
| PHF8 | Q9UPP1-2 | 0 | 0 | 0 | 0 | 0 |
| PHGDH | O43175 | 456472.38 | 734442.89 | 446388.445 | 295129.3 | 530712.31 |
| PHIP | Q8WWQ0 | 0 | 0 | 0 | 0 | 0 |
| PHKA1 | P46020-2 | 0 | 0 | 0 | 0 | 0 |
| PHKA2 | P46019 | 0 | 0 | 0 | 0 | 0 |
| PHKB | Q93100-3 | 0 | 0 | 0 | 0 | 0 |
| PHKG1 | Q16816-2 | 0 | 0 | 0 | 0 | 0 |
| PHLDB1 | Q86UU1-2 | 0 | 43835.62 | 0 | 0 | 0 |
| PHLDB2 | Q86SQ0-2 | 0 | 0 | 0 | 0 | 0 |
| PHLDB2 | Q86SQ0 | 0 | 0 | 0 | 0 | 0 |
| PHPT1 | Q9NRX4 | 149422.73 | 638723.8 | 229707.03 | 409260.34 | 211817.81 |
| PHPT1 | Q9NRX4-2 | 0 | 0 | 0 | 0 | 0 |
| PHYHD1 | Q5SRE7-3 | 0 | 0 | 0 | 0 | 0 |
| PHYKPL | Q8IUZ5-3 | 0 | 0 | 0 | 0 | 0 |
| PI16 | Q6UXB8-2 | 89551.71 | 0 | 0 | 0 | 104490.46 |
| PI4KB | Q9UBF8-2 | 0 | 0 | 0 | 0 | 0 |
| PIAS1 | O75925-2 | 0 | 0 | 0 | 0 | 0 |
| PIAS2 | O75928-2 | 0 | 0 | 0 | 0 | 0 |
| PICALM | Q13492-2 | 435881.986 | 330856.64 | 517382.91 | 76800.14 | 342137.08 |
| PIEZO2 | Q9H5I5-2 | 0 | 0 | 0 | 0 | 0 |
| PIGK | Q92643 | 0 | 0 | 40026.77 | 46952.215 | 50083.86 |
| PIGN | O95427 | 0 | 0 | 0 | 0 | 0 |
| PIGQ | Q9BRB3-2 | 0 | 15490.309 | 0 | 0 | 0 |
| PIGR | P01833 | 0 | 0 | 0 | 0 | 37752.125 |

| Gene | ID | s3_32 | s3_33 | s4_41 | s4_42 | s4_43 |
| --- | --- | --- | --- | --- | --- | --- |
| PIGS | Q96S52-2 | 30084.748 | 29926.31 | 32482.889 | 39462.66 | 0 |
| PIGT | Q969N2-2 | 0 | 0 | 0 | 0 | 0 |
| PIGT | Q969N2-5 | 35311.793 | 31866.178 | 0 | 0 | 0 |
| PIGU | Q9H490-2 | 0 | 0 | 0 | 24852.162 | 0 |
| PIGW | Q7Z7B1 | 0 | 0 | 0 | 0 | 0 |
| PIGX | Q8TBF5-2 | 0 | 0 | 0 | 0 | 0 |
| PIH1D1 | Q9NWS0 | 0 | 0 | 0 | 0 | 0 |
| PIK3R1 | P27986-4 | 0 | 0 | 0 | 0 | 0 |
| PIK3R4 | Q99570 | 0 | 0 | 0 | 0 | 0 |
| PIN1 | Q13526 | 253925.75 | 600266.5 | 338334.44 | 0 | 0 |
| PIN4 | Q9Y237-2 | 82834.01 | 0 | 158194.48 | 304046.84 | 0 |
| PIP | P12273 | 0 | 29740.604 | 0 | 0 | 0 |
| PIP4K2A | P48426-2 | 101640.45 | 0 | 0 | 0 | 94558.43 |
| PIP4K2B | P78356 | 126676.15 | 0 | 139295.84 | 0 | 127894.86 |
| PIP4K2C | Q8TBX8-3 | 85920 | 0 | 0 | 0 | 85226.3 |
| PIP5K1A | Q99755-4 | 0 | 0 | 0 | 0 | 0 |
| PIPSL | A2A3N6 | 0 | 0 | 0 | 0 | 0 |
| PIR | O00625 | 0 | 0 | 0 | 0 | 0 |
| PITHD1 | Q9GZP4-2 | 0 | 0 | 0 | 0 | 0 |
| PITPNA | Q00169 | 243349.77 | 176185.75 | 330138.1 | 273912.94 | 324756.16 |
| PITPNB | P48739-3 | 196627.86 | 294530 | 250732.86 | 0 | 220788.83 |
| PITPNB | P48739-2 | 0 | 0 | 0 | 0 | 0 |
| PITRM1 | Q5JRX3-2 | 155300.08 | 0 | 222117.06 | 0 | 126815.16 |
| PITX1 | P78337 | 0 | 0 | 0 | 0 | 0 |
| PITX2 | Q99697-2 | 0 | 0 | 0 | 0 | 0 |
| PITX3 | O75364 | 0 | 0 | 0 | 0 | 0 |
| PJA2 | O43164-2 | 0 | 0 | 0 | 0 | 0 |
| PKD2 | Q13563-3 | 0 | 0 | 0 | 0 | 0 |
| PKHD1L1 | Q86WI1 | 0 | 0 | 0 | 0 | 0 |
| PKIA | P61925 | 0 | 0 | 0 | 0 | 0 |
| PKLR | P30613-2 | 0 | 0 | 0 | 0 | 0 |
| PKLR | P30613 | 0 | 0 | 0 | 0 | 0 |
| PKM | P14618 | 6852802.65 | 9466155.832 | 10683307.86 | 9601761.204 | 9520489.193 |
| PKM | P14618-2 | 4868742.92 | 7999977.828 | 8371420.86 | 7749255.688 | 7537216.33 |
| PKN1 | Q16512-2 | 0 | 0 | 0 | 0 | 0 |
| PKN2 | Q16513-2 | 0 | 0 | 0 | 0 | 0 |
| PKNOX1 | P55347-2 | 0 | 0 | 0 | 0 | 0 |
| PKNOX2 | Q96KN3 | 0 | 0 | 0 | 0 | 0 |
| PKP1 | Q13835-2 | 129069.067 | 38648.703 | 0 | 0 | 0 |
| PKP2 | Q99959-2 | 0 | 0 | 0 | 0 | 0 |
| PKP3 | Q9Y446-2 | 0 | 0 | 0 | 0 | 0 |
| PLA2G15 | Q8NCC3 | 0 | 0 | 0 | 0 | 0 |
| PLA2G4B | P0C869-6 | 0 | 0 | 0 | 0 | 0 |

| Gene | ID | s3_32 | s3_33 | s4_41 | s4_42 | s4_43 |
| --- | --- | --- | --- | --- | --- | --- |
| PLA2G4D | Q86XP0 | 0 | 0 | 0 | 0 | 0 |
| PLAA | Q9Y263 | 112664.94 | 0 | 140374.27 | 0 | 137077.48 |
| PLAG1 | Q6DJT9-2 | 0 | 0 | 0 | 0 | 0 |
| PLAG1 | Q6DJT9 | 0 | 0 | 0 | 0 | 0 |
| PLBD1 | Q6P4A8 | 0 | 0 | 0 | 0 | 0 |
| PLCB3 | Q01970-2 | 0 | 0 | 0 | 0 | 0 |
| PLCD1 | P51178 | 79350.195 | 0 | 0 | 0 | 0 |
| PLCD4 | Q9BRC7 | 0 | 0 | 202167.98 | 0 | 166824.06 |
| PLCD4 | Q9BRC7-2 | 0 | 0 | 0 | 0 | 0 |
| PLCG1 | P19174-2 | 158039.27 | 0 | 0 | 0 | 118369.1 |
| PLCG2 | P16885 | 0 | 0 | 0 | 0 | 0 |
| PLCL1 | Q15111 | 0 | 0 | 0 | 0 | 0 |
| PLD2 | O14939-3 | 0 | 0 | 0 | 0 | 0 |
| PLD3 | Q8IV08 | 0 | 0 | 0 | 0 | 0 |
| PLEC | Q15149-6 | 179515.52 | 284737.6 | 317575.2 | 107275.53 | 173452.31 |
| PLEC | Q15149-3 | 304039.12 | 223425.79 | 348322.47 | 421300.605 | 354591.49 |
| PLEC | Q15149-9 | 304039.12 | 223425.79 | 348322.47 | 421313.41 | 354591.49 |
| PLEK | P08567 | 0 | 0 | 0 | 0 | 0 |
| PLEKHA2 | Q9HB19 | 0 | 0 | 0 | 0 | 0 |
| PLEKHA5 | Q9HAU0-2 | 0 | 29378.977 | 0 | 0 | 0 |
| PLEKHO2 | Q8TD55 | 0 | 0 | 0 | 0 | 0 |
| PLG | P00747 | 142816.23 | 0 | 185839.31 | 0 | 164790.94 |
| PLGRKT | Q9HBL7 | 0 | 0 | 0 | 0 | 0 |
| PLIN1 | O60240 | 0 | 0 | 0 | 0 | 0 |
| PLIN2 | Q99541 | 0 | 0 | 0 | 0 | 0 |
| PLIN3 | O60664-4 | 386713.44 | 711408.5 | 522980.47 | 513594.6 | 567895 |
| PLIN3 | O60664-3 | 0 | 0 | 0 | 0 | 0 |
| PLIN4 | Q96Q06-2 | 0 | 0 | 0 | 52736.723 | 0 |
| PLIN5 | Q00G26 | 0 | 0 | 0 | 0 | 0 |
| PLK1 | P53350 | 0 | 0 | 0 | 0 | 0 |
| PLN | P26678 | 0 | 0 | 0 | 0 | 0 |
| PLOD1 | Q02809-2 | 641563.1 | 994207.69 | 450429.34 | 61987.297 | 452851.37 |
| PLOD2 | O00469-2 | 0 | 321654.72 | 0 | 0 | 0 |
| PLOD3 | O60568 | 233638.02 | 624642.74 | 0 | 0 | 188248.94 |
| PLP2 | Q04941 | 0 | 0 | 0 | 0 | 0 |
| PLPBP | O94903 | 136490.62 | 0 | 202112.52 | 196352.97 | 173196.61 |
| PLPP1 | O14494-2 | 0 | 39087.098 | 0 | 0 | 0 |
| PLPP3 | O14495 | 21026.707 | 0 | 0 | 0 | 0 |
| PLRG1 | O43660 | 0 | 0 | 0 | 0 | 0 |
| PLRG1 | O43660-2 | 0 | 0 | 0 | 0 | 0 |
| PLS3 | P13797 | 499773.12 | 424364.519 | 353036.97 | 233061.58 | 357785.97 |
| PLS3 | P13797-2 | 0 | 0 | 0 | 0 | 0 |
| PLSCR1 | O15162-2 | 0 | 0 | 0 | 0 | 0 |

| Gene | ID | s3_32 | s3_33 | s4_41 | s4_42 | s4_43 |
| --- | --- | --- | --- | --- | --- | --- |
| PLSCR3 | Q9NRY6 | 0 | 0 | 0 | 0 | 0 |
| PLTP | P55058-2 | 106278.15 | 0 | 0 | 0 | 0 |
| PLVAP | Q9BX97 | 0 | 0 | 0 | 0 | 0 |
| PLXDC2 | Q6UX71 | 106062.73 | 0 | 0 | 0 | 89439.66 |
| PLXDC2 | Q6UX71-2 | 0 | 19632.996 | 0 | 0 | 0 |
| PLXNA4 | Q9HCM2 | 0 | 0 | 0 | 0 | 0 |
| PLXNB2 | O15031 | 125650.445 | 0 | 142573.03 | 0 | 107932.07 |
| PLXNC1 | O60486 | 58893.008 | 0 | 0 | 0 | 0 |
| PLXND1 | Q9Y4D7 | 0 | 0 | 0 | 0 | 0 |
| PM20D2 | Q8IYS1 | 0 | 0 | 187695.08 | 0 | 146284.58 |
| PMEL | P40967-2 | 0 | 0 | 0 | 0 | 0 |
| PMF1 | Q6P1K2-3 | 0 | 0 | 0 | 0 | 0 |
| PMF1 | Q6P1K2-4 | 0 | 0 | 0 | 0 | 0 |
| PML | P29590 | 0 | 46171.2 | 80632.44 | 67565.875 | 77598.29 |
| PML | P29590-11 | 0 | 46508.05 | 80299.03 | 0 | 76295.44 |
| PMM2 | O15305-2 | 0 | 0 | 0 | 0 | 0 |
| PMPCA | Q10713 | 111125.125 | 244457.9 | 114282.94 | 0 | 82032.03 |
| PMPCB | O75439 | 158197.42 | 0 | 164277.58 | 0 | 143751.64 |
| PMS1 | P54277-2 | 0 | 0 | 0 | 0 | 0 |
| PMVK | Q15126 | 65420.43 | 0 | 0 | 0 | 104965.85 |
| PNKD | Q8N490-2 | 0 | 0 | 0 | 0 | 0 |
| PNKP | Q96T60 | 0 | 0 | 0 | 0 | 0 |
| PNN | Q9H307 | 0 | 0 | 0 | 0 | 0 |
| PNO1 | Q9NRX1 | 0 | 0 | 0 | 0 | 0 |
| PNP | P00491 | 193639.11 | 217589.47 | 159650.84 | 0 | 140798.27 |
| PNPLA6 | Q8IY17-2 | 0 | 0 | 0 | 0 | 0 |
| PNPO | Q9NVS9-3 | 0 | 0 | 0 | 0 | 0 |
| PNPT1 | Q8TCS8 | 79039.57 | 0 | 113998.59 | 0 | 111553.695 |
| PODXL | O00592-2 | 0 | 0 | 0 | 0 | 0 |
| POF1B | Q8WVV4-1 | 0 | 0 | 0 | 0 | 0 |
| POFUT1 | Q9H488 | 150787.05 | 205172.97 | 256802.98 | 0 | 235389.03 |
| POFUT1 | Q9H488-2 | 0 | 0 | 0 | 0 | 0 |
| POFUT2 | Q9Y2G5 | 0 | 0 | 0 | 0 | 0 |
| POGLUT1 | Q8NBL1 | 0 | 0 | 0 | 0 | 0 |
| POGLUT2 | Q6UW63 | 164625.89 | 118908.02 | 0 | 0 | 160697.31 |
| POGLUT3 | Q7Z4H8 | 451475.75 | 457281.66 | 326617.22 | 306678.6 | 318735.34 |
| POGZ | Q7Z3K3-2 | 50910.418 | 54610.117 | 43921.613 | 0 | 0 |
| POLA1 | P09884 | 0 | 0 | 0 | 0 | 0 |
| POLA2 | Q14181 | 0 | 0 | 0 | 0 | 0 |
| POLB | P06746 | 0 | 0 | 0 | 0 | 0 |
| POLD1 | P28340 | 0 | 0 | 0 | 0 | 0 |
| POLD2 | P49005 | 0 | 0 | 0 | 0 | 0 |
| POLD3 | Q15054 | 0 | 0 | 0 | 0 | 0 |

| Gene | ID | s3_32 | s3_33 | s4_41 | s4_42 | s4_43 |
| --- | --- | --- | --- | --- | --- | --- |
| POLDIP2 | Q9Y2S7 | 99163.6 | 0 | 0 | 0 | 0 |
| POLDIP3 | Q9BY77-2 | 63804.668 | 53456.723 | 0 | 0 | 0 |
| POLE2 | P56282-2 | 0 | 0 | 0 | 0 | 0 |
| POLE3 | Q9NRF9 | 0 | 0 | 0 | 0 | 0 |
| POLI | Q9UNA4 | 0 | 0 | 0 | 0 | 0 |
| POLR1A | O95602 | 0 | 0 | 0 | 0 | 0 |
| POLR1C | O15160 | 0 | 346130 | 0 | 0 | 0 |
| POLR1C | O15160-2 | 0 | 0 | 0 | 0 | 0 |
| POLR1E | Q9GZS1-1 | 0 | 0 | 0 | 0 | 0 |
| POLR1F | Q3B726 | 0 | 0 | 0 | 0 | 0 |
| POLR2A | P24928 | 73306.875 | 48103.355 | 0 | 0 | 0 |
| POLR2B | P30876 | 0 | 0 | 0 | 0 | 59042.664 |
| POLR2C | P19387 | 126973.37 | 50067.03 | 216240.63 | 44583.7 | 180251.582 |
| POLR2D | O15514 | 0 | 0 | 0 | 0 | 0 |
| POLR2E | P19388 | 0 | 0 | 0 | 0 | 0 |
| POLR2G | P62487 | 0 | 0 | 0 | 0 | 46374.727 |
| POLR2H | P52434 | 195029.58 | 0 | 169369.05 | 175407.02 | 144772.52 |
| POLR2H | P52434-4 | 0 | 0 | 0 | 0 | 0 |
| POLR2I | P36954 | 0 | 0 | 0 | 0 | 0 |
| POLR2J | P52435 | 0 | 0 | 0 | 0 | 0 |
| POLR2K | P53803 | 0 | 0 | 0 | 0 | 0 |
| POLR2M | P0CAP2-3 | 0 | 0 | 0 | 0 | 0 |
| POLR2M | Q6EEV4-2 | 0 | 0 | 0 | 0 | 0 |
| POLR2M | P0CAP2-2 | 0 | 0 | 0 | 0 | 0 |
| POLR3A | O14802 | 0 | 0 | 0 | 0 | 0 |
| POLR3B | Q9NW08-2 | 0 | 0 | 0 | 0 | 0 |
| POLR3C | Q9BUI4 | 0 | 0 | 0 | 0 | 0 |
| POLR3D | P05423 | 0 | 0 | 0 | 0 | 0 |
| POM121B | A6NF01 | 0 | 0 | 0 | 0 | 0 |
| POMGNT1 | Q8WZA1-2 | 0 | 0 | 0 | 0 | 0 |
| POMGNT2 | Q8NAT1 | 0 | 0 | 0 | 0 | 0 |
| POMK | Q9H5K3 | 0 | 0 | 0 | 0 | 0 |
| POMT1 | Q9Y6A1-2 | 0 | 0 | 0 | 0 | 0 |
| PON1 | P27169 | 0 | 0 | 0 | 0 | 0 |
| PON2 | Q15165-1 | 0 | 0 | 0 | 0 | 0 |
| POR | P16435 | 85244.19 | 19636.281 | 0 | 0 | 92536.23 |
| POSTN | Q15063 | 3972143.1 | 4371316.05 | 4744982.7 | 4311819.56 | 5017200.14 |
| POSTN | Q15063-3 | 748092.75 | 1247556.1 | 1231901.6 | 799975.94 | 707400.44 |
| POTEE | Q6S8J3 | 67677972.23 | 227825304.8 | 30835286.5 | 50364711.9 | 80986184.95 |
| POTEF | A5A3E0 | 16123286.29 | 92153501.8 | 23225080.95 | 39920886.7 | 8679631.68 |
| POTEI | P0CG38 | 906837.94 | 4482676.006 | 4312587.626 | 4731377.85 | 824845.23 |
| POTEJ | P0CG39 | 405630.24 | 5442688.481 | 178111.608 | 978878.58 | 150920.865 |
| POTEKP | Q9BYX7 | 13659377.5 | 67511294.8 | 23301905.6 | 76958058 | 6284628.1 |

| Gene | ID | s3_32 | s3_33 | s4_41 | s4_42 | s4_43 |
|---|---|---|---|---|---|---|
| POU2F1 | P14859-2 | 0 | 0 | 0 | 0 | 0 |
| PPA1 | Q15181 | 247565.2 | 507318.1 | 401045.22 | 407673 | 220683.06 |
| PPA2 | Q9H2U2-2 | 0 | 0 | 0 | 0 | 0 |
| PPAN | Q9NQ55-2 | 0 | 0 | 0 | 0 | 0 |
| PPAT | Q06203 | 0 | 0 | 0 | 0 | 0 |
| PPCS | Q9HAB8-2 | 0 | 0 | 0 | 0 | 0 |
| PPDPF | Q9H3Y8-2 | 0 | 0 | 0 | 0 | 0 |
| PPDPF | Q9H3Y8 | 0 | 0 | 0 | 0 | 0 |
| PPFIA1 | Q13136-2 | 0 | 0 | 0 | 0 | 0 |
| PPFIA3 | O75145-2 | 0 | 0 | 0 | 0 | 0 |
| PPFIA4 | O75335 | 0 | 0 | 0 | 0 | 0 |
| PPFIBP1 | Q86W92-2 | 0 | 71116.484 | 52667.285 | 47951.523 | 0 |
| PPFIBP2 | Q8ND30-2 | 0 | 0 | 0 | 0 | 0 |
| PPHLN1 | Q8NEY8-2 | 0 | 0 | 0 | 0 | 0 |
| PPIA | P62937 | 3968354.74 | 6693614.445 | 4295848.45 | 4061617.02 | 2294038.21 |
| PPIAL4C | A0A0B4J2A2 | 0 | 5380624.5 | 0 | 334583.34 | 0 |
| PPIB | P23284 | 0 | 643900.1 | 0 | 0 | 50679.29 |
| PPIC | P45877 | 0 | 0 | 0 | 0 | 0 |
| PPID | Q08752 | 186767.05 | 0 | 197676.4 | 0 | 141439.95 |
| PPIE | Q9UNP9-2 | 119499.086 | 0 | 146677.9 | 0 | 143817.16 |
| PPIF | P30405 | 110345.78 | 247453.66 | 0 | 0 | 0 |
| PPIF | P30405-2 | 0 | 0 | 0 | 0 | 0 |
| PPIG | Q13427-2 | 0 | 0 | 0 | 0 | 0 |
| PPIH | O43447 | 119987.305 | 0 | 149808.67 | 0 | 138127.38 |
| PPIH | O43447-2 | 0 | 0 | 0 | 0 | 0 |
| PPIL1 | Q9Y3C6 | 0 | 0 | 0 | 0 | 0 |
| PPIL2 | Q13356-2 | 0 | 0 | 0 | 0 | 0 |
| PPIL2 | Q13356 | 0 | 0 | 0 | 0 | 0 |
| PPIL3 | Q9H2H8 | 0 | 0 | 0 | 0 | 144644.44 |
| PPIL3 | Q9H2H8-2 | 0 | 0 | 0 | 0 | 0 |
| PPIL4 | Q8WUA2 | 134216.73 | 0 | 105322.195 | 0 | 156675.48 |
| PPIP5K2 | O43314-2 | 0 | 0 | 0 | 0 | 0 |
| PPL | O60437 | 172682.195 | 39379.62 | 0 | 0 | 0 |
| PPM1A | P35813-3 | 61735.387 | 0 | 0 | 0 | 0 |
| PPM1B | O75688-2 | 0 | 0 | 0 | 0 | 0 |
| PPM1F | P49593 | 101754.305 | 243693.36 | 180795.31 | 243603.17 | 149371.14 |
| PPM1G | O15355 | 0 | 0 | 0 | 0 | 0 |
| PPME1 | Q9Y570-4 | 380687 | 201317.83 | 466619.5 | 0 | 0 |
| PPME1 | Q9Y570-2 | 0 | 0 | 0 | 0 | 0 |
| PPP1CA | P62136 | 533300.56 | 766925.75 | 533621.2 | 375609.34 | 660905.4 |
| PPP1CB | P62140 | 653998.25 | 748819.26 | 867529.365 | 810133.03 | 713139.94 |
| PPP1CC | P36873-2 | 534597.06 | 817215.19 | 528223.7 | 451334.895 | 625891.4 |
| PPP1R10 | Q96QC0 | 0 | 0 | 0 | 0 | 0 |

| Gene | ID | s3_32 | s3_33 | s4_41 | s4_42 | s4_43 |
|---|---|---|---|---|---|---|
| PPP1R11 | O60927 | 63676.83 | 0 | 0 | 0 | 119319.85 |
| PPP1R12A | O14974 | 0 | 0 | 53923.863 | 64272.535 | 93821.336 |
| PPP1R12B | O60237-6 | 0 | 0 | 0 | 69292.49 | 58579.125 |
| PPP1R12C | Q9BZL4-4 | 0 | 0 | 0 | 0 | 0 |
| PPP1R14A | Q96A00-2 | 0 | 0 | 0 | 0 | 0 |
| PPP1R14B | Q96C90 | 0 | 234322.5 | 380134.84 | 346472.66 | 377742.6 |
| PPP1R14C | Q8TAE6 | 0 | 0 | 0 | 0 | 0 |
| PPP1R18 | Q6NYC8 | 0 | 39621.105 | 0 | 0 | 0 |
| PPP1R2 | P41236 | 0 | 0 | 0 | 0 | 0 |
| PPP1R21 | Q6ZMI0 | 0 | 0 | 0 | 0 | 0 |
| PPP1R27 | Q86WC6 | 0 | 0 | 0 | 0 | 0 |
| PPP1R3A | Q16821 | 0 | 0 | 0 | 51540.984 | 0 |
| PPP1R7 | Q15435 | 190492.67 | 321944 | 279532.44 | 459753.56 | 169177.56 |
| PPP1R7 | Q15435-2 | 0 | 0 | 0 | 0 | 0 |
| PPP1R8 | Q12972 | 197000.9 | 541754.94 | 231057.81 | 196383.95 | 175460.84 |
| PPP1R8 | Q12972-2 | 0 | 0 | 0 | 0 | 0 |
| PPP1R9B | Q96SB3 | 0 | 0 | 0 | 0 | 0 |
| PPP2CA | P67775 | 335525.72 | 952847.773 | 517654.974 | 510311.72 | 553296.5 |
| PPP2CB | P62714 | 335525.72 | 908313.8 | 459630.47 | 510311.72 | 553296.5 |
| PPP2R1A | P30153 | 666787.1 | 959451.282 | 731649.734 | 741948.827 | 555627 |
| PPP2R2A | P63151 | 205984.97 | 301873.09 | 279827.675 | 236427.145 | 256798.36 |
| PPP2R2A | P63151-2 | 0 | 0 | 0 | 0 | 0 |
| PPP2R5A | Q15172 | 0 | 0 | 0 | 0 | 0 |
| PPP2R5C | Q13362-4 | 194432.83 | 0 | 0 | 0 | 0 |
| PPP2R5D | Q14738-2 | 91834.97 | 0 | 0 | 0 | 0 |
| PPP2R5E | Q16537-2 | 0 | 0 | 0 | 0 | 0 |
| PPP3CA | Q08209 | 117075.36 | 127798.77 | 154891.61 | 0 | 156047.22 |
| PPP3CB | P16298-4 | 0 | 0 | 177770.45 | 0 | 136304.77 |
| PPP3CB | P16298-2 | 0 | 0 | 0 | 0 | 0 |
| PPP3R1 | P63098 | 181969.33 | 143993.75 | 231573.47 | 579616.56 | 221206.62 |
| PPP4C | P60510 | 143674.38 | 536395.36 | 153344.88 | 0 | 117049.34 |
| PPP4R1 | Q8TF05-2 | 0 | 0 | 0 | 0 | 0 |
| PPP4R2 | Q9NY27 | 0 | 0 | 0 | 0 | 0 |
| PPP4R3A | Q6IN85-2 | 0 | 0 | 0 | 0 | 0 |
| PPP5C | P53041 | 174014.48 | 448346.28 | 231082.23 | 223705.12 | 134665.9 |
| PPP6C | O00743-3 | 0 | 222550.44 | 0 | 0 | 0 |
| PPP6R1 | Q9UPN7 | 0 | 0 | 0 | 0 | 0 |
| PPP6R3 | Q5H9R7-2 | 0 | 0 | 0 | 0 | 0 |
| PPT1 | P50897 | 0 | 439585.88 | 0 | 0 | 0 |
| PPTC7 | Q8NI37 | 0 | 0 | 0 | 0 | 0 |
| PPWD1 | Q96BP3 | 0 | 0 | 0 | 0 | 33756.996 |
| PQBP1 | O60828-2 | 0 | 0 | 0 | 0 | 0 |
| PRAF2 | O60831 | 0 | 42416.473 | 0 | 0 | 0 |

| Gene | ID | s3_32 | s3_33 | s4_41 | s4_42 | s4_43 |
|---|---|---|---|---|---|---|
| PRAMEF14 | Q5SWL7 | 0 | 0 | 0 | 0 | 0 |
| PRCC | Q92733 | 0 | 0 | 0 | 0 | 0 |
| PRCP | P42785-2 | 220045.67 | 0 | 354107.38 | 341374.16 | 281932.38 |
| PRDM11 | Q9NQV5-2 | 0 | 0 | 0 | 0 | 0 |
| PRDM16 | Q9HAZ2-2 | 0 | 0 | 0 | 0 | 0 |
| PRDX1 | Q06830 | 159780.69 | 1330679.68 | 0 | 0 | 273271.62 |
| PRDX2 | P32119 | 2046274.518 | 4430714.445 | 2520953.323 | 3995168.5 | 1835100.656 |
| PRDX3 | P30048 | 600874.75 | 2298781.5 | 1080268 | 1044793.94 | 558723 |
| PRDX3 | P30048-2 | 0 | 73345.484 | 130726.76 | 183678.074 | 0 |
| PRDX4 | Q13162 | 290833.34 | 2391549.864 | 405062.84 | 788483.6 | 179901.23 |
| PRDX5 | P30044-2 | 707060.94 | 1016144.06 | 905256.06 | 1001143 | 616295.75 |
| PRDX6 | P30041 | 7034110.816 | 5086093.827 | 15326896.99 | 7021904.25 | 10153956.84 |
| PREB | Q9HCU5 | 36535.89 | 38228.49 | 37867.54 | 0 | 0 |
| PRELP | P51888 | 104847.51 | 436071.01 | 59223.918 | 0 | 61115.504 |
| PREP | P48147 | 337767.34 | 406717.38 | 516431.75 | 410498.3 | 347924.28 |
| PREPL | Q4J6C6-4 | 240496.34 | 0 | 400017.34 | 274463.88 | 408847 |
| PREX1 | Q8TCU6-3 | 0 | 0 | 0 | 0 | 0 |
| PRG2 | P13727 | 0 | 0 | 0 | 0 | 0 |
| PRH1 | P02810 | 0 | 0 | 0 | 0 | 0 |
| PRIM1 | P49642 | 0 | 0 | 0 | 0 | 0 |
| PRKAA1 | Q13131-2 | 0 | 0 | 0 | 0 | 0 |
| PRKAA2 | P54646 | 0 | 0 | 66246.016 | 91813.234 | 94403.91 |
| PRKAB1 | Q9Y478 | 0 | 0 | 0 | 0 | 0 |
| PRKAB2 | O43741 | 0 | 0 | 101336.06 | 51789.5 | 112322.789 |
| PRKACA | P17612-2 | 761205.6 | 0 | 1104757.8 | 796024.25 | 1516793 |
| PRKACB | P22694-2 | 223654.9 | 0 | 0 | 376302.7 | 240841.61 |
| PRKAG1 | P54619-3 | 0 | 0 | 137435.2 | 0 | 0 |
| PRKAG1 | P54619-2 | 0 | 0 | 0 | 0 | 0 |
| PRKAG3 | Q9UGI9-2 | 0 | 0 | 0 | 0 | 0 |
| PRKAR1A | P10644 | 713119.25 | 706573.93 | 1808910.02 | 1905004.77 | 1308120.71 |
| PRKAR1B | P31321 | 0 | 0 | 278364.7 | 515139.78 | 185278.92 |
| PRKAR2A | P13861-2 | 193815.41 | 351939.133 | 234925.553 | 241206.54 | 179939.93 |
| PRKAR2B | P31323 | 56418.832 | 43987.7 | 0 | 0 | 0 |
| PRKCA | P17252 | 0 | 0 | 0 | 0 | 0 |
| PRKCD | Q05655 | 0 | 0 | 0 | 0 | 0 |
| PRKCE | Q02156 | 0 | 0 | 0 | 0 | 0 |
| PRKCI | P41743 | 0 | 0 | 0 | 0 | 0 |
| PRKCQ | Q04759-2 | 0 | 0 | 0 | 0 | 0 |
| PRKCSH | P14314-2 | 315632.78 | 1621453.2 | 292816.72 | 344750.1 | 133096.89 |
| PRKD2 | Q9BZL6-2 | 0 | 0 | 0 | 0 | 0 |
| PRKDC | P78527 | 491648.017 | 728282.02 | 583032.137 | 44666.883 | 422965.5 |
| PRKG1 | Q13976 | 101388.61 | 0 | 163790.6 | 0 | 134542.08 |
| PRKRA | O75569-2 | 0 | 0 | 0 | 0 | 0 |

| Gene | ID | s3_32 | s3_33 | s4_41 | s4_42 | s4_43 |
|---|---|---|---|---|---|---|
| PRMT1 | Q99873-3 | 376733.791 | 461959.04 | 529182.41 | 376660.88 | 317871.3 |
| PRMT5 | O14744-5 | 132832 | 0 | 159156.19 | 0 | 164238.95 |
| PRMT5 | O14744-2 | 0 | 34363.17 | 0 | 0 | 0 |
| PRMT6 | Q96LA8 | 0 | 0 | 0 | 0 | 0 |
| PRNP | P04156 | 0 | 0 | 0 | 0 | 0 |
| PROB1 | E7EW31 | 89037.336 | 72113.39 | 72395.195 | 84661.586 | 79034.25 |
| PROC | P04070-2 | 0 | 0 | 0 | 0 | 0 |
| PROCR | Q9UNN8 | 96704.71 | 0 | 138486.94 | 0 | 123647.24 |
| PROM1 | O43490-2 | 0 | 0 | 0 | 0 | 0 |
| PROS1 | P07225 | 0 | 0 | 0 | 0 | 0 |
| PRPF18 | Q99633 | 0 | 0 | 0 | 0 | 0 |
| PRPF19 | Q9UMS4 | 674430.87 | 1488127.31 | 740373.6 | 544068.5 | 511647.47 |
| PRPF3 | O43395 | 0 | 0 | 0 | 0 | 89748.14 |
| PRPF31 | Q8WWY3 | 238215.88 | 0 | 316004.66 | 51318.18 | 358896.93 |
| PRPF38A | Q8NAV1 | 0 | 0 | 0 | 0 | 0 |
| PRPF38B | Q5VTL8-2 | 0 | 0 | 0 | 0 | 0 |
| PRPF39 | Q86UA1 | 0 | 0 | 0 | 0 | 0 |
| PRPF4 | O43172-2 | 92538.92 | 307946.06 | 0 | 0 | 76935.8 |
| PRPF40A | O75400-2 | 0 | 215859.64 | 0 | 0 | 0 |
| PRPF40A | O75400 | 94951.36 | 101059.16 | 0 | 0 | 0 |
| PRPF4B | Q13523 | 84178.14 | 0 | 0 | 0 | 0 |
| PRPF6 | O94906-2 | 0 | 0 | 0 | 0 | 0 |
| PRPF8 | Q6P2Q9 | 318874.87 | 673600.63 | 255899.5 | 37321.69 | 227052.27 |
| PRPH | P41219-2 | 3671541.5 | 5228488.81 | 2949172.63 | 1752966.22 | 3725914.986 |
| PRPS1 | P60891 | 67661.44 | 314307.6 | 34624.21 | 0 | 91691.44 |
| PRPS2 | P11908-2 | 74123.664 | 585826 | 0 | 0 | 63600.473 |
| PRPSAP1 | Q14558-2 | 0 | 0 | 0 | 0 | 0 |
| PRPSAP2 | O60256-2 | 114518.75 | 0 | 0 | 0 | 0 |
| PRR12 | Q9ULL5 | 0 | 0 | 0 | 208230.08 | 0 |
| PRR12 | Q9ULL5-2 | 0 | 0 | 0 | 0 | 0 |
| PRR25 | Q96S07 | 0 | 0 | 0 | 0 | 0 |
| PRR32 | B1ATL7 | 0 | 0 | 0 | 0 | 0 |
| PRR33 | A8MZF0 | 0 | 0 | 0 | 0 | 0 |
| PRR4 | Q16378 | 0 | 0 | 0 | 0 | 0 |
| PRRC1 | Q96M27-2 | 58217.133 | 93609.47 | 51440.312 | 0 | 55930.484 |
| PRRC2A | P48634-2 | 0 | 0 | 0 | 0 | 0 |
| PRRC2B | Q5JSZ5-5 | 0 | 0 | 0 | 0 | 0 |
| PRRC2C | Q9Y520-3 | 0 | 0 | 0 | 0 | 0 |
| PRRC2C | Q9Y520-2 | 0 | 0 | 0 | 0 | 0 |
| PRRX1 | P54821-2 | 0 | 0 | 0 | 0 | 0 |
| PRRX2 | Q99811 | 0 | 0 | 0 | 0 | 0 |
| PRSS1 | P07477 | 0 | 0 | 0 | 0 | 0 |
| PRSS3 | P35030-2 | 0 | 0 | 0 | 0 | 0 |

| Gene | ID | s3_32 | s3_33 | s4_41 | s4_42 | s4_43 |
|---|---|---|---|---|---|---|
| PRTFDC1 | Q9NRG1 | 0 | 0 | 0 | 0 | 0 |
| PRTG | Q2VWP7 | 0 | 0 | 0 | 0 | 0 |
| PRTN3 | P24158 | 0 | 0 | 0 | 0 | 0 |
| PRUNE1 | Q86TP1-2 | 48151.92 | 0 | 77128.91 | 0 | 76482.97 |
| PRX | Q9BXM0-3 | 0 | 0 | 0 | 0 | 0 |
| PRXL2A | Q9BRX8-2 | 363832.166 | 368002.49 | 574981.432 | 427791 | 345362.65 |
| PRXL2B | Q8TBF2-2 | 0 | 0 | 0 | 0 | 51080.7 |
| PSAP | P07602-2 | 0 | 0 | 0 | 0 | 0 |
| PSAT1 | Q9Y617 | 196753.08 | 328550.38 | 137255.64 | 0 | 248772.08 |
| PSAT1 | Q9Y617-2 | 0 | 0 | 0 | 0 | 0 |
| PSEN1 | P49768-2 | 0 | 0 | 0 | 0 | 0 |
| PSIP1 | O75475 | 834058.9 | 849035.06 | 593559.56 | 578929.4 | 623210 |
| PSMA1 | P25786-2 | 312076.38 | 0 | 362955.8 | 249614.56 | 330722.38 |
| PSMA2 | P25787 | 814574.25 | 1141423.266 | 1004526.747 | 1395851.9 | 918473.154 |
| PSMA3 | P25788-2 | 0 | 662142.8 | 0 | 0 | 499759.75 |
| PSMA4 | P25789 | 324966.25 | 376343.936 | 298455.937 | 255261.77 | 526961.1 |
| PSMA5 | P28066 | 770150.4 | 1077587.68 | 660775.203 | 1027370.06 | 542972.526 |
| PSMA6 | P60900 | 1085716.6 | 725309.3 | 1329860.6 | 1072267.9 | 1115111.8 |
| PSMA6 | P60900-2 | 0 | 0 | 0 | 0 | 0 |
| PSMA7 | O14818 | 396228 | 777033.312 | 638520.827 | 707447.7 | 276766.8 |
| PSMB1 | P20618 | 237546.11 | 667382.73 | 289391.62 | 387882.53 | 154651.89 |
| PSMB10 | P40306 | 0 | 0 | 0 | 0 | 0 |
| PSMB2 | P49721 | 413252.1 | 46706.695 | 564862.266 | 514956.2 | 622666.88 |
| PSMB3 | P49720 | 903678.355 | 658308.23 | 1339677.87 | 934917.258 | 1120618.93 |
| PSMB4 | P28070 | 445099.22 | 709580.04 | 717093.82 | 723737.06 | 421582.78 |
| PSMB5 | P28074 | 555146.6 | 468484.79 | 745456.21 | 540914.582 | 626695.755 |
| PSMB5 | P28074-3 | 0 | 0 | 0 | 0 | 0 |
| PSMB6 | P28072 | 336675.16 | 0 | 305144.03 | 335128.3 | 202442.1 |
| PSMB7 | Q99436 | 573158.75 | 535233.05 | 589669.8 | 785905.6 | 304833.44 |
| PSMB8 | P28062 | 0 | 0 | 0 | 0 | 0 |
| PSMC1 | P62191 | 583034.6 | 418495.06 | 840962.566 | 659234.25 | 510290.87 |
| PSMC2 | P35998 | 626015.1 | 493092.466 | 697275.1 | 612729.473 | 543297.8 |
| PSMC3 | P17980 | 396925.4 | 465828.69 | 504294.4 | 661909.25 | 348590.53 |
| PSMC4 | P43686 | 391643.28 | 376562.35 | 542372.55 | 542896.8 | 422885.607 |
| PSMC4 | P43686-2 | 0 | 0 | 0 | 0 | 0 |
| PSMC5 | P62195 | 335215.75 | 393458.38 | 427052.9 | 434642.22 | 302752.66 |
| PSMC5 | P62195-2 | 0 | 50724.86 | 49771.254 | 48695.484 | 52781.76 |
| PSMC6 | P62333 | 436556.466 | 584364.96 | 435665.1 | 575707.8 | 279144.44 |
| PSMD1 | Q99460-2 | 259704.97 | 347556.12 | 263557.75 | 265020.7 | 245638.61 |
| PSMD10 | O75832 | 123459.914 | 327018.8 | 413258.53 | 302403.34 | 297508.88 |
| PSMD11 | O00231 | 162785.86 | 419856.06 | 214942.31 | 182603.03 | 163103.61 |
| PSMD11 | O00231-2 | 0 | 45857.816 | 0 | 0 | 0 |
| PSMD12 | O00232 | 317013.38 | 380601.464 | 384129.06 | 290703.9 | 287970.9 |

| Gene | ID | s3_32 | s3_33 | s4_41 | s4_42 | s4_43 |
|---|---|---|---|---|---|---|
| PSMD12 | O00232-2 | 0 | 0 | 0 | 0 | 0 |
| PSMD13 | Q9UNM6 | 136405.61 | 307212.94 | 141182.6 | 0 | 130350.914 |
| PSMD14 | O00487 | 601486.3 | 42902.76 | 787648.86 | 621234.5 | 751215.44 |
| PSMD2 | Q13200 | 438621.47 | 347690.9 | 379046.3 | 270041.56 | 460692.163 |
| PSMD3 | O43242 | 164715.56 | 308563.84 | 210512.45 | 0 | 102078.28 |
| PSMD4 | P55036 | 312586.2 | 946750.25 | 468966.72 | 647423.06 | 386753.78 |
| PSMD5 | Q16401 | 363171.7 | 563285.4 | 252344.06 | 0 | 266983.03 |
| PSMD5 | Q16401-2 | 0 | 0 | 0 | 0 | 0 |
| PSMD6 | Q15008 | 142415.02 | 237112.92 | 125900.46 | 0 | 103447.89 |
| PSMD6 | Q15008-4 | 0 | 0 | 0 | 0 | 0 |
| PSMD7 | P51665 | 346883.34 | 335064.4 | 495261.12 | 299426.5 | 306700.4 |
| PSMD8 | P48556 | 0 | 376201.28 | 0 | 0 | 395651.72 |
| PSMD9 | O00233 | 0 | 186623.95 | 0 | 0 | 0 |
| PSME1 | Q06323 | 355599.22 | 0 | 366866.28 | 480163.44 | 285356.2 |
| PSME2 | Q9UL46 | 280435.56 | 234900.95 | 324318.16 | 292091.9 | 270432.66 |
| PSME3 | P61289-2 | 93302.12 | 279197.12 | 0 | 0 | 0 |
| PSME3IP1 | Q9GZU8 | 0 | 0 | 0 | 0 | 0 |
| PSMF1 | Q92530 | 109936.65 | 35844.68 | 159545.915 | 53391.402 | 170530.496 |
| PSMG1 | O95456-2 | 0 | 0 | 0 | 0 | 0 |
| PSMG3 | Q9BT73 | 0 | 0 | 0 | 0 | 0 |
| PSMG4 | Q5JS54-2 | 0 | 0 | 0 | 0 | 0 |
| PSPC1 | Q8WXF1 | 301930.48 | 132274.34 | 0 | 66639.26 | 0 |
| PSPC1 | Q8WXF1-2 | 0 | 0 | 0 | 0 | 0 |
| PSPH | P78330 | 0 | 0 | 0 | 0 | 0 |
| PSRC1 | Q6PGN9-2 | 0 | 0 | 0 | 0 | 0 |
| PTBP1 | P26599-2 | 3007652.193 | 3127232.807 | 2431691.86 | 1212631.72 | 3078516.72 |
| PTBP2 | Q9UKA9-2 | 0 | 0 | 167622.95 | 0 | 131659.95 |
| PTBP3 | O95758-1 | 0 | 0 | 0 | 0 | 0 |
| PTCD3 | Q96EY7 | 0 | 0 | 0 | 0 | 0 |
| PTDSS1 | P48651 | 0 | 0 | 0 | 0 | 0 |
| PTDSS2 | Q9BVG9 | 0 | 0 | 0 | 0 | 0 |
| PTER | Q96BW5-2 | 0 | 0 | 0 | 0 | 0 |
| PTGDS | P41222 | 0 | 0 | 0 | 0 | 0 |
| PTGES2 | Q9H7Z7 | 195679.2 | 0 | 267602.94 | 0 | 153352.95 |
| PTGES3 | Q15185-4 | 0 | 648851.2 | 0 | 0 | 0 |
| PTGES3 | Q15185-2 | 0 | 0 | 0 | 0 | 0 |
| PTGFRN | Q9P2B2 | 0 | 22060.96 | 0 | 68149.53 | 0 |
| PTGIS | Q16647 | 216778.157 | 62829.05 | 223327.014 | 0 | 167777.81 |
| PTGR1 | Q14914 | 242108.44 | 290797.38 | 483380 | 492057.78 | 328991.75 |
| PTGR2 | Q8N8N7 | 0 | 0 | 0 | 0 | 0 |
| PTK2 | Q05397-5 | 0 | 0 | 0 | 0 | 0 |
| PTK2 | Q05397-2 | 0 | 0 | 0 | 0 | 0 |
| PTK7 | Q13308-6 | 202541.27 | 380329.6 | 0 | 0 | 135681.12 |

| Gene | ID | s3_32 | s3_33 | s4_41 | s4_42 | s4_43 |
| --- | --- | --- | --- | --- | --- | --- |
| PTK7 | Q13308-4 | 37820.504 | 38288.49 | 0 | 0 | 0 |
| PTMA | P06454-2 | 0 | 0 | 0 | 0 | 0 |
| PTMS | P20962 | 0 | 0 | 0 | 0 | 0 |
| PTN | P21246 | 0 | 0 | 0 | 0 | 0 |
| PTP4A2 | Q12974-3 | 0 | 0 | 0 | 0 | 0 |
| PTPA | Q15257-2 | 115385.54 | 0 | 0 | 0 | 133265.78 |
| PTPN1 | P18031 | 0 | 0 | 0 | 0 | 0 |
| PTPN11 | Q06124-1 | 130421.76 | 0 | 276859.03 | 0 | 211373.05 |
| PTPN12 | Q05209 | 0 | 0 | 39677.74 | 0 | 0 |
| PTPN12 | Q05209-2 | 0 | 0 | 0 | 0 | 26572.99 |
| PTPN21 | Q16825 | 0 | 0 | 0 | 0 | 0 |
| PTPN23 | Q9H3S7 | 47049.723 | 43100.133 | 27757.434 | 26372.186 | 70822.734 |
| PTPN6 | P29350-2 | 0 | 0 | 0 | 0 | 0 |
| PTPN6 | P29350-3 | 0 | 0 | 0 | 0 | 0 |
| PTPN9 | P43378 | 0 | 0 | 0 | 0 | 0 |
| PTPRA | P18433-6 | 0 | 0 | 0 | 0 | 0 |
| PTPRD | P23468-2 | 86327.19 | 11129.116 | 56451.074 | 0 | 74090.42 |
| PTPRF | P10586-2 | 73233.22 | 0 | 0 | 0 | 0 |
| PTPRS | Q13332-2 | 0 | 0 | 0 | 0 | 0 |
| PTRH2 | Q9Y3E5 | 0 | 67064.4 | 0 | 0 | 0 |
| PTRHD1 | Q6GMV3 | 0 | 0 | 0 | 0 | 108332.59 |
| PTX3 | P26022 | 0 | 138461.627 | 0 | 0 | 0 |
| PUDP | Q08623 | 105859.04 | 0 | 168809.83 | 244862.56 | 152164.62 |
| PUDP | Q08623-2 | 0 | 0 | 0 | 0 | 0 |
| PUF60 | Q9UHX1-2 | 547267.4 | 871988.37 | 475788.046 | 412616.3 | 429546.496 |
| PUF60 | Q9UHX1-6 | 541072 | 871988.37 | 471386.516 | 412616.3 | 432251.966 |
| PUM1 | Q14671-2 | 0 | 0 | 0 | 0 | 0 |
| PUM1 | Q14671-4 | 0 | 0 | 0 | 0 | 0 |
| PUM2 | Q8TB72-2 | 0 | 0 | 0 | 0 | 0 |
| PUM3 | Q15397 | 0 | 0 | 0 | 0 | 0 |
| PURA | Q00577 | 102960.82 | 0 | 240625.05 | 317544.72 | 149905.67 |
| PURB | Q96QR8 | 410812.62 | 0 | 483985.88 | 686871.25 | 536464.9 |
| PUS7 | Q96PZ0-2 | 0 | 0 | 0 | 0 | 0 |
| PVALB | P20472 | 0 | 0 | 228848.25 | 393216.6 | 0 |
| PWP1 | Q13610 | 0 | 0 | 0 | 0 | 0 |
| PWP2 | Q15269 | 0 | 0 | 0 | 0 | 0 |
| PWWP3A | Q2TAK8-3 | 0 | 0 | 0 | 0 | 0 |
| PXDN | Q92626 | 234600.122 | 503694.965 | 184733.24 | 68641.53 | 184491.27 |
| PXN | P49023-2 | 0 | 12302.709 | 84699.47 | 84996.92 | 90658.77 |
| PYCARD | Q9ULZ3-2 | 0 | 0 | 0 | 0 | 0 |
| PYCR1 | P32322 | 89476.44 | 593732.75 | 0 | 0 | 74188.06 |
| PYCR1 | P32322-2 | 0 | 68038.79 | 0 | 0 | 0 |
| PYCR1 | P32322-3 | 0 | 68038.79 | 0 | 0 | 0 |

| Gene | ID | s3_32 | s3_33 | s4_41 | s4_42 | s4_43 |
|---|---|---|---|---|---|---|
| PYCR2 | Q96C36 | 71543.44 | 0 | 0 | 0 | 0 |
| PYCR3 | Q53H96-2 | 0 | 0 | 0 | 0 | 0 |
| PYGB | P11216 | 507477.22 | 1080192.828 | 836794.266 | 1200974.24 | 802179.466 |
| PYGL | P06737-2 | 346782.8 | 810475.817 | 556030.16 | 798709.403 | 563037.285 |
| PYGM | P11217 | 523649.56 | 1986149.42 | 1486920.844 | 1270282.03 | 961954.686 |
| PYGO2 | Q9BRQ0 | 0 | 0 | 0 | 0 | 0 |
| PYM1 | Q9BRP8-2 | 0 | 0 | 0 | 0 | 0 |
| PZP | P20742 | 269606.66 | 0 | 226917.73 | 0 | 288657.44 |
| QARS1 | P47897 | 92586.266 | 0 | 100254.22 | 0 | 120675.42 |
| QARS1 | P47897-2 | 0 | 0 | 0 | 0 | 0 |
| QDPR | P09417 | 0 | 271567.03 | 307850.97 | 448249.44 | 138526.94 |
| QKI | Q96PU8-6 | 176689.646 | 67649.555 | 0 | 57777.61 | 0 |
| QKI | Q96PU8-3 | 0 | 0 | 0 | 0 | 0 |
| QPRT | Q15274 | 0 | 0 | 0 | 0 | 0 |
| QRICH1 | Q2TAL8 | 0 | 46746.094 | 0 | 0 | 0 |
| QRSL1 | Q9H0R6-2 | 0 | 0 | 0 | 0 | 0 |
| QSER1 | Q2KHR3-2 | 0 | 0 | 0 | 0 | 0 |
| QSOX1 | O00391-2 | 0 | 0 | 0 | 0 | 0 |
| QSOX2 | Q6ZRP7 | 0 | 24597.451 | 0 | 0 | 0 |
| QTRT1 | Q9BXR0-2 | 0 | 0 | 0 | 0 | 0 |
| QTRT2 | Q9H974-2 | 0 | 0 | 0 | 0 | 0 |
| RAB10 | P61026 | 529164.56 | 542546.06 | 736578.8 | 0 | 578898.94 |
| RAB11A | P62491 | 208189.4 | 428995.88 | 201137 | 163426.62 | 161363.4 |
| RAB11B | Q15907 | 619034.56 | 610943.5 | 577715.6 | 390272.34 | 520132.06 |
| RAB11B | Q15907-2 | 0 | 0 | 0 | 0 | 0 |
| RAB11FIP5 | Q9BXF6 | 0 | 0 | 0 | 0 | 0 |
| RAB12 | Q6IQ22 | 0 | 0 | 0 | 0 | 0 |
| RAB13 | P51153 | 0 | 0 | 0 | 0 | 0 |
| RAB14 | P61106 | 127102.56 | 946718.94 | 0 | 0 | 102163.695 |
| RAB18 | Q9NP72 | 0 | 0 | 0 | 0 | 359616.22 |
| RAB18 | Q9NP72-2 | 0 | 0 | 0 | 0 | 0 |
| RAB1A | P62820 | 1432509 | 1370879.4 | 1263611 | 587606.9 | 816469.4 |
| RAB1B | Q9H0U4 | 1184082.4 | 931043.3 | 1120224.19 | 484251.78 | 659899.3 |
| RAB1C | Q92928 | 948533.3 | 1667497.8 | 1052971.1 | 819378.4 | 447045.25 |
| RAB21 | Q9UL25 | 245589.34 | 0 | 0 | 0 | 236740.58 |
| RAB22A | Q9UL26 | 0 | 0 | 0 | 0 | 0 |
| RAB23 | Q9ULC3 | 0 | 193152.8 | 0 | 0 | 0 |
| RAB24 | Q969Q5 | 0 | 0 | 0 | 0 | 0 |
| RAB2A | P61019 | 263641.72 | 460926.06 | 546557.4 | 0 | 446614.06 |
| RAB2B | Q8WUD1 | 333496.16 | 346672.28 | 511584.56 | 0 | 410467.5 |
| RAB31 | Q13636 | 0 | 0 | 0 | 0 | 0 |
| RAB32 | Q13637 | 0 | 0 | 0 | 0 | 0 |
| RAB34 | Q9BZG1 | 144991.3 | 0 | 0 | 0 | 0 |

| Gene | ID | s3_32 | s3_33 | s4_41 | s4_42 | s4_43 |
| --- | --- | --- | --- | --- | --- | --- |
| RAB34 | P0DI83 | 0 | 0 | 0 | 0 | 0 |
| RAB35 | Q15286 | 791330.9 | 0 | 1328770.8 | 0 | 564416.94 |
| RAB3A | P20336 | 0 | 0 | 0 | 0 | 0 |
| RAB3B | P20337 | 0 | 0 | 0 | 0 | 0 |
| RAB3D | O95716 | 0 | 0 | 0 | 0 | 0 |
| RAB3GAP1 | Q15042-4 | 69256.72 | 0 | 0 | 0 | 0 |
| RAB3GAP2 | Q9H2M9 | 0 | 0 | 0 | 0 | 58677.72 |
| RAB3IL1 | Q8TBN0-2 | 0 | 0 | 0 | 0 | 0 |
| RAB43 | Q86YS6 | 0 | 0 | 0 | 0 | 0 |
| RAB4A | P20338 | 0 | 0 | 0 | 0 | 0 |
| RAB5A | P20339 | 197616.66 | 0 | 222389.98 | 218248.19 | 209632.58 |
| RAB5A | P20339-2 | 0 | 0 | 0 | 0 | 0 |
| RAB5B | P61020 | 224398.53 | 234490.08 | 316954.56 | 208456.38 | 280116.84 |
| RAB5B | P61020-2 | 0 | 0 | 0 | 0 | 0 |
| RAB5C | P51148-2 | 516850.56 | 381847.47 | 294127.62 | 209187.7 | 410391.94 |
| RAB6A | P20340 | 123015.15 | 0 | 140093.64 | 0 | 151151.38 |
| RAB6A | P20340-2 | 328278.47 | 0 | 384861.25 | 321749.34 | 264157.56 |
| RAB7A | P51149 | 264459.53 | 567146.8 | 275476.3 | 362684.4 | 180420.27 |
| RAB8A | P61006 | 217882.6 | 0 | 206456.17 | 0 | 107747.52 |
| RAB8B | Q92930 | 0 | 0 | 0 | 0 | 0 |
| RAB9A | P51151 | 0 | 0 | 0 | 0 | 102761 |
| RAB9B | Q9NP90 | 0 | 0 | 0 | 0 | 305480.44 |
| RABEP1 | Q15276-2 | 55437.477 | 0 | 92182.66 | 248884.23 | 145684.519 |
| RABEP2 | Q9H5N1-2 | 0 | 0 | 0 | 0 | 0 |
| RABGAP1 | Q9Y3P9 | 0 | 0 | 0 | 0 | 0 |
| RABGAP1 | Q9Y3P9-3 | 0 | 0 | 0 | 0 | 0 |
| RABGAP1L | Q5R372-2 | 0 | 0 | 0 | 0 | 0 |
| RABGGTA | Q92696 | 0 | 0 | 0 | 0 | 0 |
| RABIF | P47224 | 0 | 0 | 0 | 0 | 0 |
| RABL2A | Q9UBK7-2 | 0 | 0 | 0 | 0 | 0 |
| RABL3 | Q5HYI8 | 0 | 49714.797 | 0 | 0 | 0 |
| RABL6 | Q3YEC7-2 | 0 | 0 | 0 | 0 | 0 |
| RABL6 | Q3YEC7 | 0 | 0 | 0 | 0 | 0 |
| RAC1 | P63000-2 | 0 | 0 | 0 | 0 | 0 |
| RACK1 | P63244 | 1092250.82 | 1064835.04 | 1103435.84 | 748701.15 | 1084365.845 |
| RAD1 | O60671-2 | 0 | 0 | 0 | 0 | 0 |
| RAD21 | O60216 | 137872.14 | 44186.176 | 109287.23 | 0 | 185011.14 |
| RAD23A | P54725 | 291321.1 | 0 | 387964 | 650581.2 | 446963.22 |
| RAD23A | P54725-3 | 284134 | 0 | 419096.62 | 707693.9 | 490421.34 |
| RAD23A | P54725-2 | 0 | 0 | 0 | 0 | 0 |
| RAD23B | P54727 | 1254700.4 | 958028.7 | 1257931.8 | 1979166.9 | 1084083 |
| RAD23B | P54727-2 | 0 | 0 | 0 | 0 | 0 |
| RAD50 | Q92878-2 | 95819.734 | 0 | 0 | 0 | 91997.84 |

| Gene | ID | s3_32 | s3_33 | s4_41 | s4_42 | s4_43 |
|---|---|---|---|---|---|---|
| RAE1 | P78406 | 0 | 93830.86 | 0 | 0 | 0 |
| RAF1 | P04049-2 | 0 | 27586.037 | 0 | 0 | 0 |
| RAI1 | Q7Z5J4-2 | 0 | 0 | 0 | 0 | 0 |
| RAI14 | Q9P0K7-2 | 74565.18 | 424890.138 | 0 | 0 | 91432.484 |
| RALA | P11233 | 68510.195 | 0 | 149676.66 | 0 | 117217.84 |
| RALB | P11234-2 | 66833.44 | 0 | 146013.38 | 0 | 114348.99 |
| RALGAPA1 | Q6GYQ0-2 | 0 | 0 | 0 | 0 | 0 |
| RALGAPB | Q86X10-2 | 0 | 0 | 0 | 0 | 0 |
| RALGAPB | Q86X10-3 | 0 | 0 | 0 | 0 | 0 |
| RALY | Q9UKM9 | 152363.7 | 880154.336 | 133963.88 | 120027.61 | 98989.4 |
| RAN | P62826 | 1450812.4 | 1930464.6 | 1817233.48 | 680900.22 | 1293848.35 |
| RANBP1 | P43487-2 | 0 | 0 | 105446.266 | 0 | 0 |
| RANBP2 | P49792 | 106754.905 | 147911.61 | 81268.18 | 89498.29 | 88275.56 |
| RANBP3 | Q9H6Z4-2 | 0 | 255807.716 | 0 | 0 | 25005.672 |
| RANBP6 | O60518 | 157688.17 | 0 | 0 | 0 | 0 |
| RANBP9 | Q96S59-2 | 0 | 0 | 0 | 0 | 0 |
| RANGAP1 | P46060 | 0 | 0 | 0 | 0 | 129836.81 |
| RAP1A | P62834 | 503623.5 | 416851.5 | 638001 | 417379.1 | 509655.72 |
| RAP1B | P61224 | 515197.12 | 456683.7 | 638001 | 417379.1 | 524462.56 |
| RAP1B | P61224-2 | 0 | 0 | 0 | 0 | 0 |
| RAP1GDS1 | P52306-5 | 90424.42 | 0 | 104687.69 | 0 | 73531.7 |
| RAP2A | P10114 | 0 | 0 | 0 | 0 | 0 |
| RAP2B | P61225 | 144583.8 | 139049.77 | 169820.34 | 0 | 172393.62 |
| RAP2C | Q9Y3L5 | 162695.3 | 0 | 165867.36 | 0 | 160198.28 |
| RAPH1 | Q70E73 | 0 | 0 | 0 | 0 | 0 |
| RARG | P13631-2 | 0 | 0 | 0 | 0 | 0 |
| RARS1 | P54136 | 309670.7 | 412757.423 | 378516.263 | 0 | 218378.83 |
| RARS1 | P54136-2 | 0 | 0 | 0 | 0 | 0 |
| RASA1 | P20936 | 0 | 0 | 0 | 0 | 0 |
| RASA1 | P20936-2 | 0 | 0 | 0 | 0 | 0 |
| RASA2 | Q15283-2 | 0 | 0 | 0 | 0 | 0 |
| RASA4B | C9J798 | 0 | 0 | 0 | 0 | 0 |
| RASSF4 | Q9H2L5-4 | 0 | 0 | 0 | 0 | 0 |
| RAVER1 | Q8IY67-2 | 0 | 55851.805 | 0 | 0 | 0 |
| RAVER2 | Q9HCJ3-2 | 0 | 0 | 0 | 0 | 0 |
| RAX2 | Q96IS3 | 0 | 0 | 0 | 0 | 0 |
| RBBP4 | Q09028-3 | 200453.2 | 844855.3 | 150834.75 | 0 | 184270.28 |
| RBBP5 | Q15291 | 0 | 0 | 0 | 0 | 0 |
| RBBP5 | Q15291-2 | 0 | 0 | 0 | 0 | 0 |
| RBBP6 | Q7Z6E9-2 | 0 | 0 | 0 | 0 | 0 |
| RBBP7 | Q16576 | 109426.97 | 494692.03 | 0 | 345056.9 | 133730.92 |
| RBBP7 | Q16576-2 | 0 | 0 | 0 | 0 | 0 |
| RBBP9 | O75884 | 0 | 0 | 0 | 0 | 0 |

| Gene | ID | s3_32 | s3_33 | s4_41 | s4_42 | s4_43 |
| --- | --- | ---: | ---: | ---: | ---: | ---: |
| RBFOX2 | O43251-6 | 503881.95 | 267135.34 | 87094.914 | 124043.21 | 128143.484 |
| RBKS | Q9H477 | 0 | 0 | 0 | 0 | 0 |
| RBM10 | P98175-2 | 0 | 53031.996 | 0 | 0 | 0 |
| RBM12 | Q9NTZ6 | 56128.336 | 38097.883 | 31522.857 | 0 | 34690.465 |
| RBM12B | Q8IXT5 | 0 | 50420.2 | 0 | 0 | 0 |
| RBM14 | Q96PK6 | 276402.74 | 410341.78 | 79822.79 | 71173.4 | 190845.336 |
| RBM14 | Q96PK6-5 | 87620.28 | 75353.41 | 74385.89 | 64324.996 | 72800.15 |
| RBM15 | Q96T37-2 | 66757.195 | 0 | 0 | 0 | 0 |
| RBM15B | Q8NDT2 | 0 | 0 | 0 | 0 | 0 |
| RBM17 | Q96I25 | 0 | 42925.617 | 0 | 0 | 0 |
| RBM19 | Q9Y4C8 | 0 | 0 | 0 | 0 | 0 |
| RBM22 | Q9NW64 | 0 | 114906.92 | 113608.93 | 106481.79 | 115014.484 |
| RBM22 | Q9NW64-2 | 0 | 0 | 0 | 0 | 0 |
| RBM25 | P49756 | 124514.88 | 0 | 0 | 0 | 129395.195 |
| RBM25 | P49756-2 | 0 | 0 | 0 | 0 | 0 |
| RBM26 | Q5T8P6 | 0 | 0 | 0 | 0 | 0 |
| RBM26 | Q5T8P6-2 | 0 | 0 | 0 | 0 | 0 |
| RBM26 | Q5T8P6-3 | 0 | 0 | 0 | 0 | 0 |
| RBM27 | Q9P2N5 | 0 | 0 | 0 | 0 | 0 |
| RBM28 | Q9NW13-2 | 0 | 0 | 0 | 0 | 0 |
| RBM28 | Q9NW13 | 0 | 0 | 0 | 0 | 0 |
| RBM3 | P98179 | 438500.03 | 2071940.9 | 436173 | 679221.4 | 330462.56 |
| RBM33 | Q96EV2 | 0 | 0 | 0 | 0 | 0 |
| RBM34 | P42696 | 0 | 0 | 0 | 0 | 0 |
| RBM39 | Q14498-2 | 243888.03 | 631564.84 | 237231.358 | 262485.77 | 277522.395 |
| RBM4 | Q9BWF3 | 108854.07 | 215378.648 | 0 | 74624.4 | 252009.6 |
| RBM42 | Q9BTD8-2 | 0 | 96129.57 | 0 | 0 | 0 |
| RBM45 | Q8IUH3-3 | 0 | 0 | 0 | 0 | 0 |
| RBM4B | Q9BQ04 | 0 | 39317.41 | 0 | 0 | 0 |
| RBM5 | P52756 | 0 | 0 | 0 | 0 | 0 |
| RBM6 | P78332 | 0 | 0 | 0 | 0 | 0 |
| RBM7 | Q9Y580 | 0 | 0 | 0 | 0 | 0 |
| RBM8A | Q9Y5S9-2 | 729971.7 | 907489.56 | 0 | 950139.8 | 712713.3 |
| RBMS1 | P29558-2 | 0 | 0 | 0 | 0 | 0 |
| RBMS2 | Q15434 | 0 | 0 | 0 | 0 | 0 |
| RBMS3 | Q6XE24-3 | 0 | 0 | 0 | 0 | 0 |
| RBMX | P38159 | 0 | 799531.636 | 0 | 23578.246 | 0 |
| RBMX2 | Q9Y388 | 0 | 0 | 0 | 0 | 0 |
| RBP1 | P09455 | 376889.2 | 691962.94 | 452962.78 | 685314.8 | 423836.5 |
| RBP1 | P09455-2 | 0 | 0 | 0 | 0 | 0 |
| RBP4 | P02753 | 1490723.8 | 0 | 846300.3 | 0 | 721093.44 |
| RBPJ | Q06330-2 | 0 | 0 | 0 | 0 | 0 |
| RBPJ | Q06330 | 0 | 0 | 0 | 0 | 0 |

| Gene | ID | s3_32 | s3_33 | s4_41 | s4_42 | s4_43 |
|---|---|---|---|---|---|---|
| RBPMS | Q93062-3 | 0 | 0 | 0 | 0 | 0 |
| RBSN | Q9H1K0 | 0 | 0 | 0 | 0 | 0 |
| RBX1 | P62877 | 0 | 0 | 0 | 0 | 0 |
| RCC1 | P18754-2 | 169920.7 | 470545.84 | 152022.17 | 130879.27 | 145494.38 |
| RCC2 | Q9P258 | 203521.88 | 522018.023 | 136179.73 | 0 | 104795.04 |
| RCL1 | Q9Y2P8 | 0 | 0 | 0 | 0 | 0 |
| RCN1 | Q15293 | 267699.47 | 2185336.5 | 328332.16 | 883230.75 | 272056.677 |
| RCN1 | Q15293-2 | 0 | 0 | 0 | 0 | 0 |
| RCN2 | Q14257-2 | 1062196.5 | 1582855.62 | 1031258.04 | 1247020.33 | 734970.06 |
| RCN3 | Q96D15 | 506213.9 | 1195149.6 | 700214.94 | 1376793.2 | 721368.44 |
| RCOR1 | Q9UKL0 | 49890.926 | 45335.723 | 0 | 0 | 0 |
| RCOR2 | Q8IZ40 | 0 | 0 | 0 | 0 | 0 |
| RCOR3 | Q9P2K3-2 | 0 | 41384.727 | 0 | 0 | 0 |
| RCSD1 | Q6JBY9 | 0 | 0 | 0 | 285265.3 | 0 |
| RDH11 | Q8TC12-2 | 0 | 0 | 0 | 0 | 0 |
| RDH13 | Q8NBN7 | 0 | 0 | 0 | 0 | 0 |
| RDH13 | Q8NBN7-2 | 0 | 0 | 0 | 0 | 0 |
| RDH14 | Q9HBH5 | 0 | 0 | 0 | 0 | 0 |
| RDX | P35241-5 | 567811.06 | 732976.752 | 556836.505 | 562867.94 | 539555.2 |
| REC8 | O95072-2 | 0 | 0 | 0 | 0 | 0 |
| RECK | O95980 | 66553.34 | 0 | 0 | 0 | 0 |
| RECQL | P46063 | 73077.38 | 316702.34 | 0 | 0 | 81912.58 |
| REEP5 | Q00765 | 0 | 0 | 0 | 0 | 0 |
| RELA | Q04206-2 | 0 | 47969.57 | 0 | 0 | 0 |
| RELCH | Q9P260-2 | 0 | 0 | 0 | 0 | 0 |
| RELL1 | Q8IUW5 | 0 | 0 | 0 | 0 | 0 |
| REPIN1 | Q9BWE0-4 | 0 | 0 | 0 | 0 | 0 |
| REPS1 | Q96D71-2 | 0 | 44389.594 | 0 | 46464.23 | 50565.055 |
| REPS2 | Q8NFH8-3 | 0 | 0 | 0 | 0 | 0 |
| RER1 | O15258 | 0 | 0 | 0 | 46469.01 | 0 |
| RERE | Q9P2R6 | 0 | 0 | 0 | 0 | 0 |
| RETN | Q9HD89 | 0 | 0 | 0 | 0 | 0 |
| RETREG3 | Q86VR2 | 0 | 0 | 0 | 0 | 0 |
| REV1 | Q9UBZ9-2 | 0 | 0 | 0 | 0 | 0 |
| REXO2 | Q9Y3B8-2 | 0 | 0 | 0 | 0 | 0 |
| RFC1 | P35251-2 | 0 | 0 | 0 | 0 | 0 |
| RFC2 | P35250 | 83763.1 | 0 | 0 | 0 | 0 |
| RFC3 | P40938 | 0 | 0 | 0 | 0 | 0 |
| RFC3 | P40938-2 | 0 | 0 | 0 | 0 | 0 |
| RFC4 | P35249 | 95830.05 | 36465.684 | 0 | 0 | 62650.58 |
| RFC5 | P40937-2 | 0 | 0 | 0 | 0 | 0 |
| RFLNA | Q6ZTI6-2 | 0 | 0 | 0 | 0 | 0 |
| RFLNA | Q6ZTI6 | 0 | 114744.21 | 0 | 0 | 0 |

| Gene | ID | s3_32 | s3_33 | s4_41 | s4_42 | s4_43 |
| --- | --- | --- | --- | --- | --- | --- |
| RFTN1 | Q14699 | 0 | 0 | 0 | 0 | 0 |
| RFTN2 | Q52LD8 | 0 | 0 | 0 | 0 | 0 |
| RFX1 | P22670 | 0 | 0 | 0 | 0 | 0 |
| RFX2 | P48378-2 | 0 | 0 | 0 | 0 | 0 |
| RFX3 | P48380-2 | 20738.744 | 0 | 0 | 0 | 0 |
| RGN | Q15493 | 0 | 0 | 0 | 0 | 0 |
| RGS10 | O43665-1 | 0 | 0 | 0 | 0 | 0 |
| RHAG | Q02094 | 0 | 0 | 0 | 0 | 0 |
| RHBDD2 | Q6NTF9-2 | 0 | 0 | 0 | 0 | 0 |
| RHBDD3 | Q9Y3P4 | 0 | 0 | 0 | 0 | 0 |
| RHCE | P18577-10 | 0 | 0 | 0 | 0 | 0 |
| RHEB | Q15382 | 0 | 0 | 0 | 0 | 0 |
| RHOA | P61586 | 241361.12 | 587469.8 | 201334.08 | 0 | 270576.12 |
| RHOB | P62745 | 0 | 508309.62 | 0 | 0 | 249532.98 |
| RHOC | P08134 | 208700.56 | 628033.303 | 0 | 0 | 247939.61 |
| RHOG | P84095 | 0 | 0 | 0 | 0 | 0 |
| RHOJ | Q9H4E5-2 | 0 | 0 | 0 | 0 | 0 |
| RHOT1 | Q8IXI2-2 | 0 | 0 | 0 | 0 | 0 |
| RHOT2 | Q8IXI1 | 37030.31 | 39657.043 | 0 | 0 | 0 |
| RHOT2 | Q8IXI1-2 | 0 | 0 | 0 | 0 | 0 |
| RIC8A | Q9NPQ8-3 | 111474.695 | 0 | 138305.4 | 0 | 122527.734 |
| RIC8A | Q9NPQ8-4 | 110458.67 | 0 | 138331.61 | 0 | 125585.07 |
| RICTOR | Q6R327-3 | 0 | 0 | 0 | 0 | 0 |
| RIDA | P52758 | 154454.2 | 0 | 228456.4 | 0 | 212720.02 |
| RIF1 | Q5UIP0-2 | 28655.504 | 25534.428 | 0 | 0 | 0 |
| RILP | Q96NA2 | 0 | 0 | 0 | 0 | 0 |
| RILPL1 | Q5EBL4-2 | 0 | 0 | 0 | 0 | 0 |
| RIMS2 | Q9UQ26-1 | 0 | 0 | 0 | 0 | 0 |
| RING1 | Q06587-2 | 0 | 0 | 0 | 0 | 0 |
| RING1 | Q06587 | 0 | 0 | 0 | 0 | 0 |
| RINT1 | Q6NUQ1 | 33996.176 | 23164.115 | 0 | 0 | 0 |
| RIOK1 | Q9BRS2 | 0 | 0 | 0 | 0 | 0 |
| RIOK2 | Q9BVS4-2 | 0 | 0 | 0 | 0 | 0 |
| RIOX1 | Q9H6W3 | 0 | 0 | 0 | 0 | 0 |
| RIOX2 | Q8IUF8-2 | 0 | 0 | 0 | 0 | 0 |
| RIPK1 | Q13546 | 0 | 0 | 0 | 0 | 0 |
| RIPK1 | Q13546-2 | 0 | 0 | 0 | 0 | 0 |
| RIPOR1 | Q6ZS17-2 | 0 | 0 | 0 | 0 | 0 |
| RMDN1 | Q96DB5 | 128510.38 | 0 | 184192.47 | 0 | 85478.59 |
| RMDN3 | Q96TC7-2 | 48702.324 | 46498.266 | 0 | 0 | 73213.88 |
| RNASE1 | P07998 | 0 | 0 | 0 | 0 | 0 |
| RNASE3 | P12724 | 0 | 0 | 0 | 0 | 0 |
| RNASEH2A | O75792 | 0 | 0 | 0 | 0 | 0 |

| Gene | ID | s3_32 | s3_33 | s4_41 | s4_42 | s4_43 |
|---|---|---|---|---|---|---|
| RNASEH2C | Q8TDP1 | 0 | 0 | 0 | 0 | 0 |
| RNF114 | Q9Y508-2 | 0 | 0 | 0 | 0 | 0 |
| RNF121 | Q9H920 | 38690.816 | 0 | 34096.508 | 0 | 0 |
| RNF123 | Q5XPI4-2 | 0 | 0 | 0 | 0 | 0 |
| RNF2 | Q99496 | 0 | 48383.727 | 0 | 0 | 0 |
| RNF20 | Q5VTR2 | 0 | 38879.1 | 0 | 0 | 0 |
| RNF213 | Q63HN8-4 | 0 | 0 | 0 | 0 | 0 |
| RNF214 | Q8ND24 | 0 | 0 | 0 | 0 | 0 |
| RNF220 | Q5VTB9-3 | 0 | 0 | 0 | 0 | 0 |
| RNF227 | A6NIN4 | 0 | 0 | 0 | 0 | 0 |
| RNF25 | Q96BH1 | 0 | 0 | 0 | 0 | 0 |
| RNF39 | Q9H2S5 | 0 | 0 | 0 | 0 | 0 |
| RNF40 | O75150-3 | 0 | 0 | 0 | 0 | 0 |
| RNF40 | O75150 | 0 | 59693.684 | 0 | 0 | 0 |
| RNF41 | Q9H4P4-2 | 0 | 0 | 0 | 0 | 0 |
| RNF5 | Q99942 | 0 | 0 | 0 | 0 | 0 |
| RNF7 | Q9UBF6 | 0 | 0 | 0 | 0 | 0 |
| RNF7 | Q9UBF6-4 | 0 | 0 | 0 | 0 | 0 |
| RNGTT | O60942-2 | 0 | 0 | 0 | 0 | 0 |
| RNH1 | P13489 | 371082.6 | 509852.26 | 346822.6 | 560874.1 | 567182.437 |
| RNMT | O43148-2 | 128492.09 | 0 | 0 | 0 | 0 |
| RNPEP | Q9H4A4 | 0 | 0 | 164970.22 | 0 | 179872.2 |
| RNPS1 | Q15287-2 | 85630.62 | 261744.47 | 0 | 0 | 70682.24 |
| RO60 | P10155 | 149232.17 | 304597.354 | 0 | 0 | 203229.5 |
| RO60 | P10155-3 | 0 | 0 | 0 | 0 | 0 |
| ROBO1 | Q9Y6N7-2 | 0 | 0 | 0 | 0 | 0 |
| ROBO2 | Q9HCK4-2 | 0 | 0 | 0 | 0 | 0 |
| ROCK1 | Q13464 | 129089.92 | 0 | 0 | 0 | 115594.164 |
| ROCK2 | O75116 | 137017.31 | 32533.795 | 183164.915 | 56077.734 | 109495.445 |
| ROMO1 | P60602-2 | 0 | 0 | 0 | 0 | 0 |
| ROR1 | Q01973 | 0 | 0 | 0 | 0 | 0 |
| RP2 | O75695 | 0 | 0 | 0 | 0 | 0 |
| RPA1 | P27694 | 480152.4 | 510822.7 | 354296 | 230418.47 | 351703.9 |
| RPA2 | P15927-2 | 297393.75 | 328763.53 | 294452.25 | 366892.94 | 274565.34 |
| RPA3 | P35244 | 301199.12 | 580712.94 | 240126.47 | 289782.1 | 160908.42 |
| RPAP3 | Q9H6T3-2 | 0 | 0 | 0 | 0 | 0 |
| RPE | Q96AT9 | 272611.6 | 245102.72 | 224688.16 | 0 | 204197.6 |
| RPE | Q96AT9-2 | 0 | 0 | 0 | 0 | 0 |
| RPF1 | Q9H9Y2 | 0 | 0 | 0 | 0 | 0 |
| RPF2 | Q9H7B2 | 78158.586 | 0 | 0 | 0 | 87066.98 |
| RPGR | Q92834-2 | 0 | 0 | 0 | 0 | 0 |
| RPIA | P49247 | 0 | 0 | 0 | 0 | 0 |
| RPL10 | P27635 | 438199.92 | 127956.63 | 360558.91 | 193872.75 | 705108.88 |

| Gene | ID | s3_32 | s3_33 | s4_41 | s4_42 | s4_43 |
| --- | --- | --- | --- | --- | --- | --- |
| RPL10A | P62906 | 69537.45 | 522047.75 | 84245.16 | 0 | 146561.325 |
| RPL11 | P62913 | 413345.12 | 762367.85 | 515256.81 | 86852.586 | 676343.4 |
| RPL12 | P30050 | 755855.75 | 3063763.71 | 705653.06 | 677713 | 418018.38 |
| RPL13 | P26373 | 52818.01 | 19686.555 | 0 | 60801.504 | 45640.5 |
| RPL13A | P40429 | 848027.69 | 1238841.54 | 885206.25 | 229744.08 | 889143.1 |
| RPL14 | P50914 | 862517.64 | 1549327.04 | 765508.07 | 509586.56 | 792478.06 |
| RPL15 | P61313 | 283983.63 | 469339.41 | 214590.537 | 193400.985 | 212663.84 |
| RPL17 | P18621-3 | 1844475.385 | 2335029.66 | 2021002.335 | 1515817.003 | 1561659.63 |
| RPL18 | Q07020-2 | 322187.78 | 1165935.25 | 140862.08 | 134603.7 | 149471.4 |
| RPL18A | Q02543 | 141033.73 | 130690.13 | 65010.387 | 88300.238 | 55438.496 |
| RPL19 | P84098 | 0 | 0 | 0 | 0 | 0 |
| RPL21 | P46778 | 291431.16 | 1572494.72 | 119616.18 | 96278.41 | 218481.82 |
| RPL22 | P35268 | 872340.25 | 1130285.2 | 795949.44 | 548915.56 | 750437.75 |
| RPL23 | P62829 | 1149530.84 | 3718375.5 | 956428.71 | 590209.53 | 713752.36 |
| RPL23A | P62750 | 588724.2 | 387301.53 | 754813.4 | 668728 | 548467.56 |
| RPL24 | P83731 | 0 | 41936.246 | 0 | 0 | 0 |
| RPL26 | P61254 | 0 | 0 | 0 | 0 | 0 |
| RPL27 | P61353 | 0 | 1154647.5 | 0 | 0 | 0 |
| RPL27A | P46776 | 0 | 44807.938 | 0 | 0 | 0 |
| RPL28 | P46779-2 | 81147.27 | 181371.11 | 0 | 0 | 0 |
| RPL29 | P47914 | 0 | 0 | 0 | 0 | 0 |
| RPL3 | P39023 | 1977125.54 | 2312135.48 | 1927136.3 | 912937.64 | 1598698.47 |
| RPL30 | P62888 | 515039.5 | 1237000.9 | 0 | 0 | 0 |
| RPL31 | P62899 | 485026.62 | 1451728.9 | 464743.56 | 0 | 269580.25 |
| RPL31 | P62899-2 | 0 | 0 | 0 | 0 | 0 |
| RPL32 | P62910 | 0 | 76201.625 | 0 | 0 | 66997.66 |
| RPL34 | P49207 | 0 | 0 | 0 | 0 | 0 |
| RPL35 | P42766 | 0 | 1028275 | 0 | 0 | 0 |
| RPL35A | P18077 | 0 | 0 | 0 | 0 | 0 |
| RPL36 | Q9Y3U8 | 0 | 0 | 0 | 0 | 0 |
| RPL36A | P83881 | 0 | 0 | 0 | 0 | 0 |
| RPL37A | P61513 | 0 | 213863.95 | 0 | 0 | 0 |
| RPL38 | P63173 | 63243.547 | 34364.16 | 63179.395 | 0 | 0 |
| RPL39P5 | Q59GN2 | 0 | 0 | 0 | 0 | 0 |
| RPL3L | Q92901 | 0 | 0 | 54486.24 | 76055.83 | 151343.426 |
| RPL4 | P36578 | 895628.8 | 2294873.25 | 666273.806 | 251043.526 | 839172.34 |
| RPL5 | P46777 | 710335.44 | 1554405.186 | 543286.46 | 249487.86 | 563572.04 |
| RPL6 | Q02878 | 853748 | 994621.576 | 817343.777 | 203513.1 | 609932.34 |
| RPL7 | P18124 | 219471.094 | 785126.664 | 240993.39 | 158989.17 | 278249.29 |
| RPL7A | P62424 | 379342.72 | 882305.51 | 139763.05 | 173198.058 | 96926.055 |
| RPL7L1 | Q6DKI1 | 0 | 0 | 0 | 0 | 0 |
| RPL8 | P62917 | 393228.14 | 935142.158 | 174913.8 | 172457.9 | 423206.34 |
| RPL9 | P32969 | 1777800.539 | 1227661.782 | 1714031.3 | 670115.9 | 1736633.55 |

| Gene | ID | s3_32 | s3_33 | s4_41 | s4_42 | s4_43 |
|---|---|---|---|---|---|---|
| RPLP0 | P05388 | 4678706.617 | 4261453.44 | 3963468.35 | 2198328.37 | 3246686.17 |
| RPLP1 | P05386 | 1791724.2 | 2341434.8 | 1530249.74 | 1314538 | 1266027.2 |
| RPLP2 | P05387 | 717920.3 | 3333490.38 | 695941.36 | 961755.6 | 321852.38 |
| RPN1 | P04843 | 831525.64 | 727420.53 | 621285.75 | 214490.25 | 521228.084 |
| RPN2 | P04844 | 542033.62 | 666397.978 | 571736.404 | 187578.475 | 434353.97 |
| RPP30 | P78346-2 | 0 | 0 | 0 | 0 | 0 |
| RPRD1A | Q96P16 | 0 | 0 | 0 | 0 | 0 |
| RPRD1B | Q9NQG5 | 131274.17 | 567136.647 | 180957.16 | 0 | 116374.21 |
| RPRD2 | Q5VT52-2 | 0 | 0 | 0 | 0 | 0 |
| RPRD2 | Q5VT52-3 | 0 | 45287.316 | 0 | 0 | 0 |
| RPS10 | P46783 | 338766.56 | 1636811.5 | 490461.84 | 557912.6 | 197972.62 |
| RPS11 | P62280 | 637548.76 | 1310756.95 | 480511.144 | 136698.52 | 325640.265 |
| RPS12 | P25398 | 599769.4 | 1476987.765 | 411533.11 | 434337.3 | 602206.6 |
| RPS13 | P62277 | 601364.84 | 1019081.27 | 837665.447 | 161317.27 | 503747.73 |
| RPS14 | P62263 | 100075.35 | 1606358.5 | 96630.19 | 278293.94 | 31938.572 |
| RPS15 | P62841 | 1111336.2 | 58494.914 | 808065.06 | 472886.3 | 784222.25 |
| RPS15A | P62244 | 524931.25 | 947027.94 | 686469.2 | 0 | 549946.3 |
| RPS16 | P62249 | 0 | 0 | 0 | 0 | 0 |
| RPS17 | P08708 | 2126040.8 | 1038926.83 | 2018662.81 | 832773.31 | 2115866.836 |
| RPS18 | P62269 | 0 | 29365.47 | 0 | 0 | 0 |
| RPS19 | P39019 | 0 | 1789640.2 | 0 | 0 | 0 |
| RPS2 | P15880 | 723025.9 | 1438023.14 | 642672.82 | 334694.51 | 561918.88 |
| RPS20 | P60866 | 0 | 0 | 0 | 0 | 0 |
| RPS20 | P60866-2 | 0 | 0 | 0 | 0 | 0 |
| RPS21 | P63220 | 70898.12 | 624858.31 | 160296.235 | 227053.64 | 124852.27 |
| RPS23 | P62266 | 356609.5 | 723851.17 | 453088.22 | 344639.47 | 334945.667 |
| RPS24 | P62847-2 | 686323.075 | 2300443.77 | 480619.94 | 0 | 532606.75 |
| RPS25 | P62851 | 0 | 0 | 0 | 0 | 0 |
| RPS26 | P62854 | 1107136.5 | 0 | 0 | 0 | 0 |
| RPS27 | P42677 | 0 | 307226.94 | 0 | 0 | 0 |
| RPS27A | P62979 | 3737415 | 19563220.72 | 2709661.38 | 2981060.54 | 2840854.88 |
| RPS27L | Q71UM5 | 0 | 307226.94 | 0 | 0 | 0 |
| RPS28 | P62857 | 0 | 0 | 0 | 0 | 0 |
| RPS29 | P62273 | 0 | 0 | 0 | 0 | 0 |
| RPS3 | P23396 | 1741408.77 | 2414779.823 | 1361173.09 | 850072.477 | 1334414.05 |
| RPS3A | P61247 | 3081020.695 | 1599763.73 | 2541816.19 | 1341421.8 | 2521040.67 |
| RPS4X | P62701 | 786578.195 | 1456487.67 | 835374.427 | 160638.831 | 708650.03 |
| RPS4Y1 | P22090 | 72591.57 | 0 | 0 | 0 | 0 |
| RPS5 | P46782 | 420350.12 | 1127652.19 | 415591.89 | 88628.22 | 582490.16 |
| RPS6 | P62753 | 552807.43 | 857029.15 | 141191.27 | 150196.23 | 589363.11 |
| RPS6KA1 | Q15418-2 | 0 | 0 | 0 | 0 | 0 |
| RPS6KA3 | P51812 | 0 | 0 | 0 | 0 | 0 |
| RPS6KB1 | P23443-2 | 0 | 0 | 0 | 0 | 0 |

| Gene | ID | s3_32 | s3_33 | s4_41 | s4_42 | s4_43 |
|---|---|---|---|---|---|---|
| RPS7 | P62081 | 2467941.5 | 1712518.09 | 2500946.68 | 1194978.32 | 2322128.905 |
| RPS8 | P62241 | 613313.56 | 1549297.62 | 551749.03 | 424995.07 | 376055.286 |
| RPS9 | P46781 | 145243.33 | 99827.945 | 106912.875 | 165722.2 | 235329.78 |
| RPSA | P08865 | 2632755.75 | 3427672.874 | 1727311.13 | 1679664.105 | 1873472.034 |
| RPTOR | Q8N122-3 | 0 | 0 | 0 | 0 | 0 |
| RPUSD2 | Q8IZ73 | 0 | 0 | 0 | 0 | 0 |
| RRAGA | Q7L523 | 0 | 0 | 0 | 0 | 0 |
| RRAGC | Q9HB90 | 0 | 0 | 0 | 0 | 0 |
| RRAGD | Q9NQL2 | 0 | 0 | 0 | 0 | 0 |
| RRAS | P10301 | 0 | 0 | 176976.3 | 0 | 72842.9 |
| RRAS2 | P62070-3 | 0 | 0 | 0 | 0 | 0 |
| RRBP1 | Q9P2E9 | 343271.276 | 861372.955 | 236250.7 | 392775.15 | 177963.98 |
| RRM1 | P23921 | 280985.25 | 682351.8 | 0 | 0 | 214143.98 |
| RRM2 | P31350-2 | 0 | 0 | 0 | 0 | 0 |
| RRM2B | Q7LG56-6 | 0 | 0 | 0 | 0 | 83977.51 |
| RRP12 | Q5JTH9-2 | 0 | 23726.22 | 0 | 0 | 0 |
| RRP15 | Q9Y3B9 | 0 | 0 | 0 | 0 | 0 |
| RRP1B | Q14684-2 | 0 | 26264.553 | 0 | 0 | 0 |
| RRP7A | Q9Y3A4 | 0 | 0 | 0 | 0 | 0 |
| RRP9 | O43818 | 0 | 0 | 0 | 0 | 0 |
| RRS1 | Q15050 | 0 | 0 | 0 | 0 | 0 |
| RSBN1 | Q5VWQ0 | 0 | 0 | 0 | 0 | 0 |
| RSBN1L | Q6PCB5 | 0 | 0 | 0 | 0 | 0 |
| RSC1A1 | Q92681 | 0 | 0 | 0 | 0 | 0 |
| RSF1 | Q96T23-2 | 0 | 22509.773 | 0 | 0 | 0 |
| RSL1D1 | O76021 | 0 | 0 | 0 | 0 | 0 |
| RSL24D1 | Q9UHA3 | 0 | 0 | 0 | 0 | 0 |
| RSRC2 | Q7L4I2-2 | 0 | 0 | 0 | 0 | 0 |
| RSU1 | Q15404 | 304605.47 | 268181.3 | 446086.06 | 481767.47 | 326793.22 |
| RSU1 | Q15404-2 | 0 | 0 | 0 | 0 | 0 |
| RTCA | O00442-2 | 92008.13 | 0 | 104031.17 | 111751.34 | 91842.11 |
| RTCB | Q9Y3I0 | 421912.47 | 364591.095 | 569322.3 | 549431.9 | 435715.38 |
| RTF1 | Q92541 | 91086.016 | 0 | 0 | 0 | 0 |
| RTF2 | Q9BY42 | 0 | 0 | 0 | 0 | 0 |
| RTKN | Q9BST9-2 | 0 | 0 | 0 | 0 | 0 |
| RTKN | Q9BST9 | 0 | 0 | 0 | 0 | 0 |
| RTL1 | A6NKG5 | 0 | 0 | 40579.285 | 33916.36 | 0 |
| RTN1 | Q16799 | 0 | 0 | 0 | 0 | 0 |
| RTN1 | Q16799-3 | 0 | 0 | 0 | 0 | 0 |
| RTN1 | Q16799-2 | 0 | 0 | 0 | 0 | 0 |
| RTN2 | O75298 | 160703.52 | 0 | 656226.6 | 481990.12 | 220990.22 |
| RTN2 | O75298-3 | 118256.58 | 44386.812 | 165930.27 | 131252.64 | 97225.65 |
| RTN3 | O95197-2 | 0 | 0 | 0 | 0 | 0 |

| Gene | ID | s3_32 | s3_33 | s4_41 | s4_42 | s4_43 |
| --- | --- | --- | --- | --- | --- | --- |
| RTN3 | O95197-3 | 0 | 0 | 0 | 0 | 0 |
| RTN4 | Q9NQC3 | 1897822.609 | 870775.62 | 2367300.76 | 1577265.916 | 1709166.78 |
| RTN4 | Q9NQC3-2 | 1895223.46 | 793843.86 | 2291971.7 | 1373296.35 | 1502550.34 |
| RTN4 | Q9NQC3-3 | 411226.03 | 230294.33 | 646641.2 | 316358.4 | 302817.9 |
| RTN4IP1 | Q8WWV3-2 | 0 | 0 | 0 | 0 | 0 |
| RTRAF | Q9Y224 | 341301.88 | 525414.597 | 434511.74 | 477269.12 | 330840.16 |
| RUFY1 | Q96T51 | 0 | 0 | 0 | 0 | 0 |
| RUNX1T1 | Q06455-2 | 0 | 0 | 0 | 0 | 0 |
| RUSF1 | Q96GQ5 | 0 | 0 | 0 | 0 | 0 |
| RUVBL1 | Q9Y265 | 482796.15 | 1047114.525 | 484280.42 | 601274.15 | 378106.92 |
| RUVBL2 | Q9Y230 | 303246.837 | 500085.876 | 337917.267 | 327784.25 | 166366.11 |
| RUVBL2 | Q9Y230-2 | 0 | 0 | 0 | 0 | 0 |
| RXRA | P19793-2 | 0 | 0 | 0 | 0 | 0 |
| RXRB | P28702-3 | 0 | 0 | 0 | 0 | 0 |
| RYR1 | P21817-2 | 54463.31 | 39874.99 | 303805.86 | 447346.175 | 237941.67 |
| RYR3 | Q15413-2 | 57005.27 | 41753.07 | 116604.82 | 94895.29 | 59811.168 |
| S100A1 | P23297 | 0 | 1476839.8 | 123274.17 | 192219.33 | 0 |
| S100A10 | P60903 | 274132.71 | 595402.077 | 144540.8 | 383872.84 | 120064.82 |
| S100A11 | P31949 | 1294889.38 | 1464697.006 | 1418678.8 | 1080385 | 1113546.4 |
| S100A12 | P80511 | 0 | 0 | 0 | 0 | 0 |
| S100A13 | Q99584 | 0 | 0 | 0 | 0 | 0 |
| S100A16 | Q96FQ6 | 0 | 0 | 0 | 0 | 0 |
| S100A3 | P33764 | 0 | 0 | 0 | 0 | 0 |
| S100A4 | P26447 | 0 | 0 | 0 | 0 | 30667.82 |
| S100A6 | P06703 | 57158.656 | 0 | 34907.258 | 0 | 58923.19 |
| S100A7 | P31151 | 0 | 0 | 0 | 0 | 0 |
| S100A7L2 | Q5SY68 | 0 | 0 | 0 | 0 | 0 |
| S100A8 | P05109 | 0 | 0 | 0 | 0 | 0 |
| S100A9 | P06702 | 0 | 0 | 0 | 0 | 0 |
| S100B | P04271 | 578801.5 | 431430.2 | 409238.03 | 214242.98 | 362129.28 |
| S100P | P25815 | 0 | 0 | 0 | 0 | 0 |
| SAA1 | P0DJI8 | 0 | 0 | 0 | 0 | 0 |
| SAAL1 | Q96ER3 | 0 | 0 | 0 | 0 | 0 |
| SACM1L | Q9NTJ5 | 156245.828 | 43380.227 | 33364.89 | 0 | 119538.66 |
| SACS | Q9NZJ4-2 | 0 | 0 | 113681.14 | 0 | 0 |
| SACS | Q9NZJ4 | 45009.312 | 10806.933 | 35994.445 | 60922.3 | 0 |
| SAE1 | Q9UBE0 | 279449.3 | 583030.44 | 249154.75 | 0 | 254799.34 |
| SAE1 | Q9UBE0-2 | 0 | 0 | 0 | 0 | 0 |
| SAFB | Q15424-3 | 307509.37 | 508541.894 | 232379.74 | 277526.65 | 179242.355 |
| SAFB2 | Q14151 | 264479.22 | 441831.28 | 76199.76 | 65639 | 156129.216 |
| SALL1 | Q9NSC2-2 | 0 | 0 | 0 | 0 | 0 |
| SAMD1 | Q6SPF0 | 0 | 0 | 0 | 0 | 0 |
| SAMD4A | Q9UPU9-2 | 0 | 0 | 0 | 0 | 0 |

| Gene | ID | s3_32 | s3_33 | s4_41 | s4_42 | s4_43 |
|---|---|---|---|---|---|---|
| SAMD4B | Q5PRF9 | 0 | 0 | 0 | 0 | 0 |
| SAMHD1 | Q9Y3Z3 | 125649.69 | 0 | 160911.66 | 110075.625 | 128936.5 |
| SAMM50 | Q9Y512 | 107066.082 | 101836.787 | 103431.645 | 75927.45 | 76906.914 |
| SAP130 | Q9H0E3-2 | 0 | 0 | 0 | 0 | 0 |
| SAP130 | Q9H0E3-3 | 0 | 0 | 0 | 0 | 0 |
| SAP18 | O00422-2 | 346851.34 | 307698.685 | 315448.06 | 301997.16 | 347167.2 |
| SAP30 | O75446 | 0 | 0 | 0 | 0 | 0 |
| SAP30BP | Q9UHR5-2 | 0 | 0 | 0 | 0 | 0 |
| SAR1A | Q9NR31 | 360021.6 | 243420.56 | 573757.56 | 313025.38 | 394467.38 |
| SAR1A | Q9NR31-2 | 0 | 0 | 0 | 0 | 0 |
| SAR1B | Q9Y6B6 | 0 | 0 | 0 | 0 | 0 |
| SARDH | Q9UL12 | 0 | 0 | 0 | 0 | 0 |
| SARDH | Q9UL12-2 | 0 | 0 | 0 | 0 | 0 |
| SARNP | P82979 | 77756.516 | 0 | 93244.4 | 152196.78 | 97239.195 |
| SARS1 | P49591 | 256221.53 | 291548.53 | 257402.97 | 307703.8 | 320223.5 |
| SARS2 | Q9NP81 | 0 | 0 | 0 | 0 | 0 |
| SART1 | O43290 | 62946.68 | 0 | 0 | 0 | 0 |
| SART3 | Q15020-4 | 0 | 0 | 0 | 0 | 0 |
| SASH1 | O94885 | 0 | 0 | 0 | 0 | 0 |
| SASH3 | O75995 | 0 | 0 | 0 | 0 | 0 |
| SAT2 | Q96F10 | 0 | 0 | 0 | 0 | 0 |
| SBDS | Q9Y3A5 | 276119.2 | 0 | 643419.2 | 834565.9 | 436213.16 |
| SBF1 | O95248-4 | 0 | 0 | 0 | 0 | 0 |
| SBNO1 | A3KN83-2 | 0 | 0 | 0 | 0 | 0 |
| SBSN | Q6UWP8 | 0 | 0 | 0 | 0 | 0 |
| SBSPON | Q8IVN8 | 0 | 0 | 0 | 0 | 0 |
| SCAF1 | Q9H7N4 | 0 | 0 | 0 | 0 | 0 |
| SCAF4 | O95104-2 | 0 | 66233.92 | 0 | 0 | 0 |
| SCAF8 | Q9UPN6-2 | 0 | 73835.98 | 0 | 0 | 0 |
| SCAI | Q8N9R8-2 | 0 | 0 | 0 | 0 | 0 |
| SCAMP1 | O15126 | 0 | 0 | 0 | 0 | 0 |
| SCAMP2 | O15127 | 0 | 0 | 0 | 0 | 0 |
| SCAMP3 | O14828 | 0 | 0 | 0 | 0 | 0 |
| SCAMP4 | Q969E2-2 | 0 | 0 | 0 | 0 | 0 |
| SCARA3 | Q6AZY7 | 0 | 24056.982 | 0 | 0 | 0 |
| SCARA5 | Q6ZMJ2-2 | 0 | 17174.047 | 0 | 0 | 0 |
| SCARB2 | Q14108 | 256389.34 | 292711.84 | 200750.88 | 0 | 207928.89 |
| SCCPDH | Q8NBX0 | 250395.23 | 0 | 344936.56 | 0 | 272140.5 |
| SCD5 | Q86SK9-2 | 0 | 0 | 0 | 0 | 0 |
| SCEL | O95171-2 | 0 | 0 | 0 | 0 | 0 |
| SCFD1 | Q8WVM8 | 340320.6 | 391370.718 | 357714.46 | 71737.586 | 267489.87 |
| SCFD2 | Q8WU76-2 | 18453.904 | 17937.83 | 10868.282 | 0 | 0 |
| SCGB2A1 | O75556 | 0 | 0 | 0 | 0 | 0 |

| Gene | ID | s3_32 | s3_33 | s4_41 | s4_42 | s4_43 |
|---|---|---|---|---|---|---|
| SCIN | Q9Y6U3 | 0 | 0 | 0 | 0 | 0 |
| SCIN | Q9Y6U3-3 | 0 | 0 | 0 | 0 | 0 |
| SCLY | Q96I15 | 0 | 0 | 0 | 0 | 0 |
| SCML2 | Q9UQR0 | 0 | 0 | 0 | 0 | 0 |
| SCN1B | Q07699 | 0 | 0 | 0 | 0 | 0 |
| SCN7A | Q01118 | 50900.426 | 23202.95 | 38662.406 | 0 | 0 |
| SCOC | Q9UIL1-2 | 0 | 0 | 0 | 0 | 0 |
| SCP2 | P22307-8 | 0 | 0 | 0 | 0 | 0 |
| SCP2 | P22307 | 0 | 0 | 0 | 0 | 0 |
| SCPEP1 | Q9HB40 | 0 | 0 | 0 | 0 | 0 |
| SCPEP1 | Q9HB40-2 | 0 | 0 | 0 | 0 | 0 |
| SCRIB | Q14160-3 | 34798.883 | 32169.71 | 0 | 0 | 0 |
| SCRN1 | Q12765-2 | 363007.5 | 462871.7 | 268923.1 | 433151.53 | 258162.33 |
| SCRN2 | Q96FV2-2 | 0 | 0 | 0 | 0 | 0 |
| SCRN3 | Q0VDG4-2 | 0 | 0 | 231358.25 | 216067.95 | 189400.45 |
| SCUBE3 | Q8IX30-2 | 0 | 0 | 0 | 0 | 0 |
| SCYL1 | Q96KG9-2 | 0 | 0 | 0 | 0 | 0 |
| SCYL1 | Q96KG9-6 | 0 | 0 | 0 | 0 | 0 |
| SCYL2 | Q6P3W7 | 0 | 0 | 0 | 0 | 0 |
| SDC1 | P18827 | 0 | 0 | 0 | 0 | 0 |
| SDC2 | P34741 | 0 | 0 | 0 | 0 | 0 |
| SDCBP | O00560-2 | 344975.78 | 374066.704 | 455835.7 | 309690.155 | 304533.2 |
| SDCBP2 | Q9H190 | 0 | 0 | 0 | 0 | 0 |
| SDF2 | Q99470 | 0 | 0 | 0 | 0 | 0 |
| SDF2L1 | Q9HCN8 | 0 | 0 | 0 | 0 | 0 |
| SDF4 | Q9BRK5 | 122901.64 | 218169.33 | 0 | 0 | 93251.84 |
| SDHA | P31040 | 374559.23 | 679305.664 | 449779.88 | 558976.3 | 400175.9 |
| SDHA | P31040-2 | 0 | 0 | 24890.918 | 0 | 0 |
| SDHB | P21912 | 0 | 86141.55 | 61944.17 | 28493.34 | 202685.97 |
| SDHC | Q99643-3 | 0 | 0 | 0 | 0 | 0 |
| SDK2 | Q58EX2-2 | 0 | 0 | 0 | 0 | 0 |
| SDK2 | Q58EX2-3 | 27174.312 | 37852.355 | 47869.516 | 0 | 0 |
| SDR16C5 | Q8N3Y7 | 0 | 0 | 0 | 0 | 0 |
| SDR39U1 | Q9NRG7 | 0 | 0 | 0 | 0 | 0 |
| SEC11A | P67812-3 | 0 | 37375.473 | 0 | 49032.055 | 0 |
| SEC13 | P55735-3 | 563762.474 | 1139328.79 | 98881.695 | 102649.805 | 549698.13 |
| SEC14L3 | Q9UDX4 | 0 | 0 | 0 | 0 | 0 |
| SEC16A | O15027-2 | 24288.215 | 91108.848 | 48320.723 | 0 | 58146.188 |
| SEC22A | Q96IW7 | 0 | 0 | 0 | 0 | 0 |
| SEC22B | O75396 | 199712.44 | 903361.87 | 65462.66 | 50914.527 | 68468.836 |
| SEC23A | Q15436 | 412074.72 | 484323.452 | 332860.76 | 133409.38 | 379112.86 |
| SEC23IP | Q9Y6Y8 | 0 | 0 | 0 | 0 | 0 |
| SEC23IP | Q9Y6Y8-2 | 0 | 82159.36 | 0 | 0 | 0 |

| Gene | ID | s3_32 | s3_33 | s4_41 | s4_42 | s4_43 |
| --- | --- | --- | --- | --- | --- | --- |
| SEC24A | O95486 | 38696.062 | 66506.084 | 0 | 0 | 17754.414 |
| SEC24B | O95487-2 | 39271.605 | 89262.394 | 0 | 0 | 0 |
| SEC24C | P53992 | 101807.381 | 91560.928 | 165596.13 | 0 | 136130.62 |
| SEC24D | O94855-2 | 125595.845 | 142051.354 | 0 | 0 | 0 |
| SEC31A | O94979-2 | 412657.378 | 501248.47 | 380014.76 | 311098.03 | 358696.616 |
| SEC31A | O94979-10 | 0 | 31590.475 | 0 | 0 | 0 |
| SEC61A1 | P61619 | 112099.52 | 188673.73 | 56351.918 | 0 | 62885.96 |
| SEC61B | P60468 | 0 | 0 | 0 | 0 | 0 |
| SEC61G | P60059 | 0 | 0 | 0 | 0 | 0 |
| SEC62 | Q99442 | 0 | 0 | 0 | 0 | 0 |
| SEC63 | Q9UGP8 | 30573.312 | 33298.117 | 0 | 0 | 0 |
| SEH1L | Q96EE3-1 | 100907.27 | 89610.15 | 0 | 0 | 0 |
| SEL1L | Q9UBV2 | 124118.654 | 80201.505 | 82013.7 | 67274.519 | 171360.104 |
| SELENBP1 | Q13228 | 317512.2 | 458180.38 | 464578.72 | 479661.84 | 279960.22 |
| SELENBP1 | Q13228-4 | 0 | 0 | 0 | 0 | 0 |
| SELENBP1 | Q13228-2 | 0 | 0 | 0 | 0 | 0 |
| SELENOF | O60613 | 424682.75 | 372488.8 | 0 | 0 | 0 |
| SELENOH | Q8IZQ5 | 0 | 0 | 0 | 0 | 0 |
| SELENOI | Q9C0D9 | 0 | 0 | 0 | 0 | 0 |
| SELENOW | P63302 | 0 | 0 | 164848.1 | 0 | 237988.73 |
| SELP | P16109 | 0 | 0 | 0 | 0 | 0 |
| SEMA3C | Q99985 | 0 | 0 | 0 | 0 | 0 |
| SEMA6D | Q8NFY4-3 | 0 | 0 | 0 | 0 | 0 |
| SEMG1 | P04279-2 | 0 | 0 | 0 | 0 | 0 |
| SEMG2 | Q02383 | 0 | 0 | 0 | 0 | 0 |
| SENP1 | Q9P0U3-2 | 0 | 0 | 0 | 0 | 0 |
| SENP3 | Q9H4L4 | 0 | 53966.11 | 0 | 0 | 0 |
| SENP8 | Q96LD8 | 0 | 0 | 0 | 0 | 0 |
| SEPHS1 | P49903 | 244225.66 | 361846.84 | 263355.72 | 326420.38 | 275475.25 |
| SEPHS1 | P49903-3 | 0 | 0 | 0 | 0 | 0 |
| SEPTIN10 | Q9P0V9-2 | 122412.58 | 637305.227 | 175747.62 | 0 | 136524.25 |
| SEPTIN11 | Q9NVA2 | 1724053.447 | 1116829.52 | 1124032.712 | 1001091.95 | 1591806.99 |
| SEPTIN2 | Q15019-2 | 827337.22 | 2362583.76 | 943702.39 | 949602.25 | 499309 |
| SEPTIN3 | Q9UH03-2 | 0 | 0 | 0 | 0 | 0 |
| SEPTIN4 | O43236-2 | 104082.96 | 0 | 177638.95 | 0 | 110560.68 |
| SEPTIN5 | Q99719 | 97058.72 | 468862.253 | 162335.02 | 0 | 129411.9 |
| SEPTIN5 | Q99719-2 | 0 | 0 | 0 | 0 | 0 |
| SEPTIN6 | Q14141-2 | 196946.23 | 932106.78 | 0 | 0 | 152150.2 |
| SEPTIN7 | Q16181-2 | 1841316.5 | 1886500.515 | 1852193.66 | 1732735.195 | 1493448.414 |
| SEPTIN8 | Q92599-2 | 427192.3 | 630416.05 | 401983.2 | 425852 | 464003.56 |
| SEPTIN9 | Q9UHD8-5 | 1082852.713 | 1227784.09 | 851371.136 | 788138.32 | 825484.974 |
| SERBP1 | Q8NC51 | 0 | 0 | 0 | 1030370.5 | 0 |
| SERBP1 | Q8NC51-3 | 1332749.4 | 0 | 1241771.8 | 1258812.6 | 1297273.6 |

| Gene | ID | s3_32 | s3_33 | s4_41 | s4_42 | s4_43 |
| --- | --- | --- | --- | --- | --- | --- |
| SERINC1 | Q9NRX5 | 0 | 0 | 0 | 0 | 0 |
| SERPINA1 | P01009 | 4315275 | 1650554.295 | 4533543.398 | 6945615.016 | 2843102.555 |
| SERPINA10 | Q9UK55 | 0 | 0 | 0 | 0 | 0 |
| SERPINA3 | P01011 | 183432.66 | 0 | 202007.53 | 310460.4 | 140474.39 |
| SERPINA4 | P29622 | 259749.28 | 0 | 239885.44 | 0 | 247269.84 |
| SERPINA5 | P05154 | 0 | 0 | 57652.047 | 0 | 50148.902 |
| SERPINA6 | P08185 | 100126.2 | 0 | 108894.38 | 0 | 124164.61 |
| SERPINA7 | P05543 | 0 | 0 | 0 | 0 | 0 |
| SERPINB1 | P30740 | 114635.07 | 0 | 0 | 0 | 134278.94 |
| SERPINB10 | P48595 | 0 | 0 | 0 | 0 | 0 |
| SERPINB12 | Q96P63-2 | 0 | 0 | 0 | 0 | 0 |
| SERPINB13 | Q9UIV8 | 0 | 0 | 0 | 0 | 0 |
| SERPINB14 | P01012 | 0 | 0 | 0 | 0 | 0 |
| SERPINB2 | P05120 | 0 | 0 | 0 | 0 | 0 |
| SERPINB3 | P29508 | 0 | 0 | 0 | 0 | 0 |
| SERPINB3 | P29508-2 | 0 | 0 | 0 | 0 | 0 |
| SERPINB4 | P48594 | 0 | 0 | 0 | 0 | 0 |
| SERPINB5 | P36952 | 0 | 0 | 0 | 0 | 0 |
| SERPINB6 | P35237 | 183116.97 | 358059.44 | 305596.06 | 357987.4 | 279694.66 |
| SERPINB7 | O75635-2 | 0 | 0 | 0 | 0 | 0 |
| SERPINB9 | P50453 | 0 | 0 | 0 | 0 | 0 |
| SERPINC1 | P01008 | 347789.38 | 0 | 357329.62 | 298818.25 | 296482.25 |
| SERPIND1 | P05546 | 202681.47 | 0 | 165614.11 | 0 | 153064.69 |
| SERPINE1 | P05121-2 | 0 | 0 | 0 | 0 | 0 |
| SERPINE2 | P07093-2 | 0 | 0 | 0 | 0 | 0 |
| SERPINF1 | P36955 | 201362.9 | 825120.2 | 272557.12 | 439117.5 | 134614.45 |
| SERPINF2 | P08697 | 258390.72 | 0 | 257681.7 | 0 | 261485.25 |
| SERPINF2 | P08697-2 | 0 | 0 | 0 | 0 | 0 |
| SERPING1 | P05155-2 | 170867.33 | 0 | 133766.88 | 0 | 0 |
| SERPINH1 | P50454 | 3465156.22 | 10121812.12 | 2694621.86 | 3355058.39 | 2154873.44 |
| SERPINI1 | Q99574 | 0 | 0 | 0 | 0 | 0 |
| SESN1 | Q9Y6P5-2 | 0 | 0 | 0 | 0 | 0 |
| SESN3 | P58005-3 | 0 | 0 | 0 | 0 | 0 |
| SESTD1 | Q86VW0 | 0 | 0 | 0 | 0 | 0 |
| SET | Q01105 | 1647765.9 | 2949365.8 | 1659632 | 1747166.1 | 1411648.1 |
| SET | Q01105-2 | 1683687.5 | 3004883.2 | 1735906.2 | 1770714.4 | 1420382 |
| SETD1A | O15047 | 0 | 0 | 0 | 226869.56 | 0 |
| SETD2 | Q9BYW2-2 | 0 | 0 | 0 | 0 | 0 |
| SETD3 | Q86TU7 | 0 | 0 | 0 | 0 | 0 |
| SETD7 | Q8WTS6 | 272767.16 | 0 | 486573.78 | 296773.72 | 351132.84 |
| SETD9 | Q8NE22-2 | 0 | 0 | 0 | 0 | 0 |
| SETDB1 | Q15047-3 | 0 | 0 | 0 | 0 | 0 |
| SF1 | Q15637-2 | 354409.44 | 505905.06 | 339986.72 | 0 | 292741.8 |

| Gene | ID | s3_32 | s3_33 | s4_41 | s4_42 | s4_43 |
|---|---|---|---|---|---|---|
| SF1 | Q15637-5 | 91359.26 | 127659.72 | 138629.62 | 144937.52 | 143643.22 |
| SF1 | Q15637-6 | 91359.26 | 127659.72 | 138629.62 | 144937.52 | 143643.22 |
| SF3A1 | Q15459 | 351115.97 | 841777.8 | 368615.516 | 268312.28 | 342705.74 |
| SF3A2 | Q15428 | 0 | 794836.652 | 0 | 0 | 42266.215 |
| SF3A3 | Q12874 | 162811.1 | 493214.77 | 0 | 110418.234 | 102312.42 |
| SF3B1 | O75533 | 269061.242 | 447035.372 | 293498.69 | 39349.41 | 150667.81 |
| SF3B2 | Q13435 | 299787.78 | 669599.38 | 271610.54 | 381086.964 | 256678.915 |
| SF3B3 | Q15393 | 337581.86 | 599835.066 | 416263.03 | 84878.234 | 275592.286 |
| SF3B4 | Q15427 | 173309.12 | 68319.23 | 259158.31 | 75195.94 | 276734.8 |
| SF3B5 | Q9BWJ5 | 0 | 0 | 0 | 0 | 0 |
| SF3B6 | Q9Y3B4 | 0 | 396834.58 | 0 | 0 | 0 |
| SFN | P31947 | 653454.6 | 1179708.8 | 589638.44 | 744046.75 | 632211.9 |
| SFN | P31947-2 | 0 | 0 | 0 | 0 | 0 |
| SFPQ | P23246 | 910030.754 | 2077484.86 | 535308.752 | 671934.67 | 373971.56 |
| SFRP1 | Q8N474 | 0 | 0 | 0 | 0 | 0 |
| SFSWAP | Q12872-2 | 0 | 0 | 0 | 0 | 0 |
| SFT2D3 | Q587I9 | 0 | 0 | 0 | 0 | 0 |
| SFXN1 | Q9H9B4 | 0 | 62397.375 | 63110.137 | 67327.82 | 72333.22 |
| SFXN3 | Q9BWM7 | 39361.527 | 108154.13 | 66682.586 | 67768.195 | 71143.04 |
| SGCA | Q16586 | 0 | 0 | 0 | 0 | 0 |
| SGCA | Q16586-2 | 0 | 0 | 0 | 0 | 0 |
| SGCB | Q16585 | 123491.29 | 34245.11 | 53841.02 | 78626.195 | 78276.984 |
| SGCD | Q92629-2 | 34477.984 | 0 | 57103.76 | 79408.3 | 104958.234 |
| SGCE | O43556-3 | 0 | 0 | 343135.625 | 58801.516 | 101126.61 |
| SGCG | Q13326 | 31767.225 | 0 | 240688.373 | 90655.41 | 100926.516 |
| SGPL1 | O95470 | 0 | 58282.254 | 0 | 0 | 0 |
| SGSH | P51688 | 0 | 0 | 0 | 0 | 0 |
| SGTA | O43765 | 0 | 375080.66 | 0 | 0 | 0 |
| SGTB | Q96EQ0 | 0 | 0 | 0 | 0 | 0 |
| SH2D4A | Q9H788-2 | 0 | 0 | 0 | 0 | 0 |
| SH3BGR | P55822 | 89247.195 | 0 | 629729.44 | 999363.5 | 352737.88 |
| SH3BGRL | O75368 | 374242.4 | 710239.8 | 509285.72 | 773696.9 | 242820.31 |
| SH3BGRL2 | Q9UJC5 | 0 | 0 | 0 | 0 | 0 |
| SH3BGRL3 | Q9H299 | 0 | 0 | 0 | 0 | 0 |
| SH3BP1 | Q9Y3L3-2 | 0 | 0 | 0 | 0 | 0 |
| SH3BP5L | Q7L8J4 | 0 | 0 | 0 | 0 | 0 |
| SH3GL1 | Q99961 | 0 | 452592.44 | 0 | 0 | 83971.945 |
| SH3GLB1 | Q9Y371-2 | 374387 | 0 | 743861.23 | 941237.357 | 561155.324 |
| SH3GLB1 | Q9Y371-3 | 0 | 0 | 0 | 0 | 0 |
| SH3GLB2 | Q9NR46-2 | 0 | 0 | 214235.28 | 238254.71 | 165610.932 |
| SH3KBP1 | Q96B97-2 | 119598.46 | 0 | 0 | 0 | 0 |
| SH3PXD2A | Q5TCZ1-3 | 0 | 0 | 0 | 0 | 0 |
| SH3PXD2B | A1X283 | 0 | 0 | 0 | 0 | 0 |

| Gene | ID | s3_32 | s3_33 | s4_41 | s4_42 | s4_43 |
|---|---|---|---|---|---|---|
| SHANK2 | Q9UPX8-3 | 0 | 0 | 0 | 0 | 0 |
| SHC1 | P29353-2 | 0 | 0 | 0 | 0 | 0 |
| SHC1 | P29353-6 | 0 | 65244.742 | 0 | 0 | 0 |
| SHISA4 | Q96DD7 | 0 | 0 | 0 | 0 | 0 |
| SHMT1 | P34896-2 | 124383.414 | 0 | 0 | 0 | 0 |
| SHMT2 | P34897-3 | 176669.94 | 519775.4 | 154923.94 | 0 | 144817.23 |
| SHMT2 | P34897-2 | 0 | 0 | 0 | 0 | 0 |
| SHOC2 | Q9UQ13 | 0 | 0 | 0 | 0 | 0 |
| SHOX | O15266-2 | 0 | 0 | 0 | 0 | 0 |
| SHOX2 | O60902-2 | 0 | 0 | 0 | 0 | 0 |
| SHPK | Q9UHJ6 | 0 | 0 | 0 | 0 | 0 |
| SHROOM3 | Q8TF72 | 0 | 0 | 0 | 0 | 0 |
| SIGMAR1 | Q99720 | 35199.09 | 35589.645 | 23318.107 | 0 | 0 |
| SIK2 | Q9H0K1 | 0 | 0 | 0 | 0 | 0 |
| SIK3 | Q9Y2K2-7 | 0 | 0 | 0 | 0 | 0 |
| SIN3A | Q96ST3 | 36000.34 | 39096.496 | 0 | 0 | 0 |
| SIPA1 | Q96FS4 | 0 | 0 | 0 | 0 | 0 |
| SIPA1L2 | Q9P2F8 | 0 | 0 | 0 | 0 | 0 |
| SIRPA | P78324-4 | 0 | 0 | 0 | 0 | 0 |
| SIRT1 | Q96EB6-2 | 0 | 0 | 0 | 0 | 0 |
| SIRT2 | Q8IXJ6-2 | 121331.01 | 0 | 182127.19 | 0 | 173292.69 |
| SIRT3 | Q9NTG7 | 0 | 0 | 0 | 0 | 0 |
| SIRT5 | Q9NXA8-2 | 0 | 0 | 0 | 0 | 0 |
| SIX1 | Q15475 | 0 | 0 | 0 | 0 | 0 |
| SIX4 | Q9UIU6 | 0 | 0 | 0 | 0 | 0 |
| SKI | P12755 | 0 | 0 | 0 | 0 | 0 |
| SKIV2L | Q15477 | 0 | 24625.824 | 0 | 0 | 0 |
| SKP1 | P63208 | 374819.5 | 328255.442 | 439264.68 | 361799.38 | 523141.03 |
| SKP1 | P63208-2 | 0 | 0 | 0 | 0 | 0 |
| SLAIN2 | Q9P270 | 0 | 0 | 0 | 0 | 59150.723 |
| SLC12A2 | P55011-3 | 0 | 0 | 0 | 0 | 0 |
| SLC12A7 | Q9Y666 | 0 | 0 | 0 | 0 | 0 |
| SLC12A9 | Q9BXP2 | 0 | 0 | 0 | 0 | 0 |
| SLC16A1 | P53985 | 0 | 0 | 0 | 0 | 0 |
| SLC16A3 | O15427 | 0 | 0 | 0 | 0 | 0 |
| SLC1A4 | P43007-2 | 0 | 0 | 0 | 0 | 0 |
| SLC1A5 | Q15758-2 | 0 | 0 | 0 | 0 | 0 |
| SLC22A3 | O75751 | 0 | 0 | 0 | 0 | 0 |
| SLC25A1 | P53007 | 0 | 0 | 0 | 0 | 0 |
| SLC25A10 | Q9UBX3-2 | 0 | 0 | 0 | 0 | 0 |
| SLC25A11 | Q02978 | 136353.874 | 164067.976 | 180227.16 | 162655.657 | 113769.516 |
| SLC25A12 | O75746 | 130409.164 | 115609.752 | 111759.19 | 81694.766 | 80011.94 |
| SLC25A13 | Q9UJS0-2 | 64469.617 | 69219.3125 | 57578.723 | 56380.81 | 58069.06 |

| Gene | ID | s3_32 | s3_33 | s4_41 | s4_42 | s4_43 |
| --- | --- | --- | --- | --- | --- | --- |
| SLC25A20 | O43772 | 0 | 0 | 0 | 0 | 0 |
| SLC25A22 | Q9H936 | 24228.234 | 0 | 0 | 0 | 0 |
| SLC25A24 | Q6NUK1 | 58574.62 | 87558.24 | 103546.56 | 93946.086 | 102195.99 |
| SLC25A25 | Q6KCM7-2 | 0 | 0 | 0 | 0 | 0 |
| SLC25A3 | Q00325-2 | 68826.63 | 67041.22 | 177091.45 | 202396.906 | 253959.454 |
| SLC25A3 | Q00325 | 67285.98 | 65576.62 | 92376.9 | 145316 | 54226.387 |
| SLC25A4 | P12235 | 1115516.2 | 1291962.696 | 1070154.99 | 491235.82 | 686382.42 |
| SLC25A42 | Q86VD7 | 0 | 0 | 0 | 0 | 0 |
| SLC25A46 | Q96AG3 | 28015.977 | 0 | 0 | 0 | 0 |
| SLC25A5 | P05141 | 1124201.52 | 1357067.12 | 1197128.99 | 1139249.87 | 758011.27 |
| SLC25A6 | P12236 | 1119701.28 | 1350963.12 | 1179294.06 | 475013.08 | 750526.7 |
| SLC26A2 | P50443 | 0 | 0 | 0 | 0 | 0 |
| SLC27A1 | Q6PCB7 | 32903.996 | 26741.607 | 0 | 0 | 0 |
| SLC27A3 | Q5K4L6-2 | 0 | 0 | 0 | 0 | 0 |
| SLC27A3 | Q5K4L6 | 0 | 0 | 0 | 0 | 0 |
| SLC27A4 | Q6P1M0-2 | 0 | 0 | 0 | 0 | 0 |
| SLC27A5 | Q9Y2P5-2 | 0 | 0 | 0 | 0 | 0 |
| SLC29A4 | Q7RTT9-2 | 0 | 0 | 0 | 0 | 0 |
| SLC2A1 | P11166 | 0 | 0 | 0 | 0 | 0 |
| SLC2A4 | P14672 | 0 | 0 | 0 | 0 | 0 |
| SLC2A5 | P22732 | 0 | 0 | 0 | 0 | 0 |
| SLC30A5 | Q8TAD4-3 | 0 | 0 | 0 | 0 | 0 |
| SLC30A6 | Q6NXT4-2 | 0 | 21042.557 | 0 | 0 | 0 |
| SLC30A7 | Q8NEW0 | 0 | 0 | 0 | 0 | 0 |
| SLC30A9 | Q6PML9 | 0 | 0 | 0 | 0 | 0 |
| SLC35B1 | P78383-2 | 0 | 0 | 0 | 0 | 0 |
| SLC35B4 | Q969S0-2 | 0 | 0 | 0 | 0 | 0 |
| SLC35E1 | Q96K37 | 0 | 0 | 0 | 0 | 0 |
| SLC37A4 | O43826-2 | 0 | 0 | 0 | 0 | 0 |
| SLC38A10 | Q9HBR0 | 0 | 0 | 0 | 0 | 0 |
| SLC38A2 | Q96QD8-2 | 0 | 0 | 0 | 0 | 0 |
| SLC39A14 | Q15043-2 | 0 | 31042.084 | 0 | 0 | 0 |
| SLC39A6 | Q13433-2 | 0 | 0 | 0 | 0 | 0 |
| SLC39A7 | Q92504 | 0 | 0 | 0 | 0 | 0 |
| SLC3A2 | P08195-3 | 0 | 0 | 0 | 0 | 0 |
| SLC3A2 | P08195-2 | 0 | 0 | 0 | 0 | 0 |
| SLC41A3 | Q96GZ6-2 | 0 | 0 | 0 | 0 | 0 |
| SLC44A1 | Q8WWI5-2 | 0 | 0 | 0 | 0 | 0 |
| SLC44A2 | Q8IWA5-3 | 120862.73 | 105061.7 | 152901.14 | 0 | 151152.17 |
| SLC44A2 | Q8IWA5-2 | 24393.2 | 38467.137 | 39525.543 | 0 | 0 |
| SLC4A1 | P02730 | 246893.15 | 82809.99 | 52517.02 | 46382.99 | 197956.18 |
| SLC4A1AP | Q9BWU0 | 0 | 0 | 0 | 0 | 0 |
| SLC4A3 | P48751-2 | 0 | 0 | 0 | 0 | 0 |

| Gene | ID | s3_32 | s3_33 | s4_41 | s4_42 | s4_43 |
|---|---|---|---|---|---|---|
| SLC4A7 | Q9Y6M7-12 | 0 | 0 | 0 | 0 | 0 |
| SLC66A3 | Q8N755 | 0 | 0 | 0 | 0 | 0 |
| SLC6A20 | Q9NP91-2 | 0 | 0 | 0 | 0 | 0 |
| SLC7A2 | P52569-2 | 0 | 0 | 0 | 0 | 0 |
| SLC9A3R1 | O14745 | 0 | 0 | 0 | 0 | 0 |
| SLC9A3R2 | Q15599-2 | 0 | 0 | 0 | 0 | 0 |
| SLIRP | Q9GZT3-2 | 0 | 0 | 0 | 0 | 0 |
| SLIT2 | O94813-2 | 0 | 0 | 0 | 0 | 0 |
| SLIT3 | O75094-2 | 0 | 0 | 0 | 0 | 0 |
| SLK | Q9H2G2-2 | 114181.695 | 0 | 103161.66 | 0 | 119015.9 |
| SLMAP | Q14BN4-2 | 0 | 0 | 43867.83 | 116349.05 | 56342.75 |
| SLTM | Q9NWH9 | 0 | 36889.062 | 0 | 12229.237 | 0 |
| SLU7 | O95391 | 0 | 0 | 0 | 0 | 0 |
| SMAD1 | Q15797 | 0 | 0 | 0 | 0 | 0 |
| SMAD2 | Q15796-2 | 0 | 0 | 0 | 0 | 0 |
| SMAD3 | P84022 | 0 | 0 | 0 | 0 | 0 |
| SMAD4 | Q13485 | 66029.17 | 0 | 0 | 0 | 0 |
| SMAP | O00193 | 0 | 0 | 0 | 0 | 0 |
| SMAP1 | Q8IYB5-2 | 0 | 0 | 0 | 0 | 0 |
| SMARCA1 | P28370 | 0 | 0 | 0 | 0 | 0 |
| SMARCA1 | P28370-2 | 0 | 0 | 0 | 0 | 0 |
| SMARCA2 | P51531-2 | 96380.31 | 0 | 0 | 0 | 0 |
| SMARCA4 | P51532-2 | 100114.55 | 0 | 0 | 0 | 0 |
| SMARCA5 | O60264 | 0 | 0 | 0 | 0 | 0 |
| SMARCAD1 | Q9H4L7-2 | 0 | 0 | 0 | 0 | 0 |
| SMARCB1 | Q12824-2 | 0 | 85850.33 | 0 | 0 | 117945.72 |
| SMARCC1 | Q92922 | 473315.54 | 515328.2 | 298638.28 | 316472.34 | 181492.48 |
| SMARCC2 | Q8TAQ2-2 | 163786.92 | 284928.3 | 163361.89 | 210317.16 | 99752.24 |
| SMARCC2 | Q8TAQ2 | 70204.35 | 76241.99 | 0 | 45742.527 | 0 |
| SMARCD1 | Q96GM5-2 | 121301.07 | 58904.76 | 0 | 0 | 0 |
| SMARCD2 | Q92925 | 121301.07 | 0 | 0 | 0 | 0 |
| SMARCD2 | Q92925-2 | 0 | 55174.77 | 0 | 0 | 0 |
| SMARCD3 | Q6STE5-2 | 121301.07 | 0 | 0 | 0 | 0 |
| SMARCD3 | Q6STE5 | 0 | 55717.914 | 0 | 0 | 0 |
| SMARCE1 | Q969G3-2 | 198854.75 | 356632 | 205591.9 | 0 | 0 |
| SMARCE1 | Q969G3-3 | 0 | 75436.11 | 0 | 0 | 0 |
| SMC1A | Q14683 | 161496.073 | 276379.15 | 60410.633 | 65823.91 | 181325.64 |
| SMC2 | O95347-2 | 100705.61 | 31484.516 | 0 | 0 | 0 |
| SMC3 | Q9UQE7 | 180764.36 | 399357.36 | 92118.41 | 0 | 88867.59 |
| SMC4 | Q9NTJ3 | 0 | 0 | 0 | 0 | 0 |
| SMC4 | Q9NTJ3-2 | 0 | 0 | 0 | 0 | 0 |
| SMC6 | Q96SB8-2 | 0 | 0 | 0 | 0 | 0 |
| SMCHD1 | A6NHR9 | 0 | 0 | 0 | 0 | 0 |

| Gene | ID | s3_32 | s3_33 | s4_41 | s4_42 | s4_43 |
|---|---|---|---|---|---|---|
| SMCHD1 | A6NHR9-2 | 0 | 0 | 0 | 0 | 0 |
| SMDT1 | Q9H4I9 | 0 | 0 | 0 | 0 | 0 |
| SMIM20 | Q8N5G0-2 | 0 | 0 | 0 | 0 | 0 |
| SMN1 | Q16637-2 | 0 | 0 | 0 | 0 | 0 |
| SMNDC1 | O75940 | 0 | 218289.19 | 0 | 0 | 0 |
| SMPD4 | Q9NXE4-4 | 35438.652 | 35423.562 | 0 | 0 | 0 |
| SMPX | Q9UHP9 | 0 | 0 | 0 | 0 | 0 |
| SMS | P52788 | 217140.1 | 0 | 291416.12 | 321811.1 | 378337.25 |
| SMS | P52788-2 | 0 | 0 | 0 | 0 | 0 |
| SMTN | P53814-5 | 88885.805 | 0 | 371155.26 | 435313.27 | 472732.09 |
| SMTN | P53814-2 | 0 | 0 | 0 | 0 | 0 |
| SMTNL1 | A8MU46 | 141782.3 | 0 | 380156.53 | 360155.06 | 274819.4 |
| SMTNL2 | Q2TAL5 | 0 | 0 | 0 | 40962.26 | 0 |
| SMU1 | Q2TAY7 | 211501.36 | 526638.56 | 208220.56 | 195691.22 | 175885.73 |
| SMU1 | Q2TAY7-2 | 0 | 0 | 0 | 0 | 0 |
| SMYD1 | Q8NB12 | 269751.2 | 0 | 421028.89 | 546694.646 | 544860.808 |
| SMYD3 | Q9H7B4-3 | 0 | 0 | 0 | 0 | 0 |
| SMYD5 | Q6GMV2 | 0 | 0 | 0 | 0 | 0 |
| SNAP23 | O00161 | 111766.25 | 0 | 0 | 0 | 86477.086 |
| SNAP23 | O00161-2 | 0 | 0 | 0 | 0 | 0 |
| SNAP25 | P60880 | 0 | 0 | 0 | 0 | 0 |
| SNAP29 | O95721 | 0 | 0 | 0 | 0 | 0 |
| SNAP47 | Q5SQN1-4 | 0 | 0 | 0 | 0 | 0 |
| SNAPIN | O95295 | 0 | 0 | 0 | 0 | 0 |
| SNCA | P37840 | 0 | 227364.97 | 0 | 0 | 0 |
| SNCG | O76070 | 62036.64 | 346001.12 | 0 | 0 | 0 |
| SND1 | Q7KZF4 | 1028960.94 | 1526089.87 | 786008.5 | 539028 | 682953.25 |
| SNF8 | Q96H20-2 | 0 | 0 | 0 | 0 | 0 |
| SNIP1 | Q8TAD8 | 0 | 0 | 0 | 0 | 0 |
| SNRNP200 | O75643 | 314595.444 | 542258.385 | 328815.68 | 0 | 222571.78 |
| SNRNP27 | Q8WVK2 | 0 | 0 | 0 | 0 | 0 |
| SNRNP40 | Q96DI7 | 118375.47 | 489914.8 | 192631.7 | 0 | 171202.1 |
| SNRNP48 | Q6IEG0 | 0 | 0 | 0 | 0 | 0 |
| SNRNP70 | P08621 | 0 | 0 | 0 | 0 | 0 |
| SNRPA | P09012 | 276743.88 | 409040.2 | 258211.6 | 189461.88 | 198574.3 |
| SNRPA1 | P09661 | 559970.2 | 755224.75 | 487167.6 | 0 | 265867.94 |
| SNRPB | P14678-2 | 0 | 40687.816 | 0 | 0 | 0 |
| SNRPB2 | P08579 | 0 | 319231.28 | 0 | 0 | 0 |
| SNRPC | P09234 | 0 | 0 | 0 | 0 | 0 |
| SNRPD1 | P62314 | 177037.121 | 384906.46 | 204033.68 | 50581.58 | 212015.4 |
| SNRPD2 | P62316 | 190717.92 | 818735.914 | 101686.09 | 0 | 0 |
| SNRPD3 | P62318-2 | 321486.035 | 1702324.43 | 225244.415 | 107240.76 | 562906.38 |
| SNRPE | P62304 | 190833.28 | 135268.19 | 208145.564 | 0 | 333920.94 |

| Gene | ID | s3_32 | s3_33 | s4_41 | s4_42 | s4_43 |
|---|---|---|---|---|---|---|
| SNRPF | P62306 | 0 | 0 | 0 | 0 | 0 |
| SNRPGP15 | A8MWD9 | 0 | 102385.02 | 0 | 0 | 0 |
| SNTA1 | Q13424 | 0 | 0 | 72309.945 | 112502.445 | 173000.86 |
| SNTB1 | Q13884 | 102883.43 | 0 | 285144.954 | 65338.098 | 212998.228 |
| SNTB2 | Q13425 | 0 | 39970.957 | 37259.523 | 0 | 44559.652 |
| SNU13 | P55769 | 0 | 0 | 0 | 0 | 0 |
| SNW1 | Q13573 | 211097.69 | 62591.164 | 232823.756 | 70678.836 | 252545.74 |
| SNX1 | Q13596-2 | 0 | 0 | 0 | 0 | 0 |
| SNX12 | Q9UMY4-1 | 105683.016 | 0 | 213514.64 | 264688.5 | 291641.72 |
| SNX17 | Q15036-2 | 126909.07 | 0 | 175018.47 | 0 | 169873.33 |
| SNX18 | Q96RF0-2 | 0 | 0 | 0 | 0 | 0 |
| SNX2 | O60749 | 0 | 0 | 0 | 0 | 0 |
| SNX2 | O60749-2 | 0 | 0 | 0 | 0 | 0 |
| SNX27 | Q96L92-3 | 0 | 30312.836 | 0 | 0 | 125902.555 |
| SNX3 | O60493 | 0 | 0 | 0 | 0 | 126849.82 |
| SNX30 | Q5VWJ9 | 0 | 0 | 0 | 0 | 0 |
| SNX4 | O95219-2 | 0 | 0 | 0 | 0 | 0 |
| SNX5 | Q9Y5X3 | 0 | 351749.03 | 0 | 0 | 0 |
| SNX6 | Q9UNH7 | 229750.69 | 387155.94 | 233675 | 278116.66 | 202946.94 |
| SNX6 | Q9UNH7-2 | 0 | 0 | 0 | 0 | 0 |
| SNX8 | Q9Y5X2 | 0 | 0 | 0 | 0 | 0 |
| SNX9 | Q9Y5X1 | 177258.08 | 16598.656 | 208606.83 | 192661.22 | 205437.08 |
| SOAT1 | P35610-2 | 0 | 0 | 0 | 0 | 0 |
| SOD1 | P00441 | 114805.12 | 0 | 177844.8 | 257673.73 | 240345.6 |
| SOD2 | P04179 | 202810.47 | 418918.47 | 478211.22 | 436252.66 | 342429.94 |
| SOD2 | P04179-3 | 0 | 0 | 0 | 0 | 0 |
| SOD3 | P08294 | 0 | 0 | 0 | 0 | 0 |
| SON | P18583-2 | 102567.72 | 135220.16 | 100603.4 | 73248.695 | 92752.664 |
| SORBS1 | Q9BX66-2 | 0 | 0 | 0 | 0 | 0 |
| SORBS1 | Q9BX66-10 | 100760.04 | 118537.055 | 100782.664 | 95707.78 | 96504.18 |
| SORBS1 | Q9BX66-11 | 99037.4 | 116839.19 | 98865.7 | 95803.79 | 95823.84 |
| SORBS1 | Q9BX66-6 | 138383.47 | 131398.12 | 86440.04 | 89176.13 | 86983.33 |
| SORBS2 | O94875-11 | 0 | 59455.656 | 0 | 0 | 0 |
| SORBS2 | O94875-10 | 0 | 72235.664 | 0 | 0 | 0 |
| SORBS3 | O60504-2 | 0 | 0 | 0 | 0 | 0 |
| SORBS3 | O60504 | 0 | 0 | 0 | 0 | 0 |
| SORCS2 | Q96PQ0 | 0 | 0 | 0 | 0 | 0 |
| SORD | Q00796 | 156057.03 | 494576.84 | 0 | 0 | 0 |
| SORD | Q00796-2 | 0 | 0 | 0 | 0 | 0 |
| SORT1 | Q99523-2 | 0 | 0 | 0 | 0 | 0 |
| SOS2 | Q07890-2 | 0 | 0 | 0 | 0 | 0 |
| SOX5 | P35711-2 | 0 | 63341.715 | 0 | 0 | 0 |
| SOX6 | P35712-2 | 0 | 0 | 0 | 0 | 0 |

| Gene | ID | s3_32 | s3_33 | s4_41 | s4_42 | s4_43 |
|---|---|---|---|---|---|---|
| SOX9 | P48436 | 0 | 0 | 0 | 0 | 0 |
| SP1 | P08047-3 | 0 | 0 | 0 | 0 | 0 |
| SP2 | Q02086-2 | 0 | 0 | 0 | 0 | 0 |
| SP3 | Q02447-2 | 0 | 0 | 0 | 0 | 0 |
| SP3 | Q02447 | 0 | 0 | 0 | 0 | 0 |
| SP4 | Q02446 | 0 | 0 | 0 | 0 | 0 |
| SPAG7 | O75391 | 200233.27 | 0 | 0 | 0 | 154162.33 |
| SPAG9 | O60271 | 86247.45 | 0 | 112287.92 | 0 | 91217.016 |
| SPAG9 | O60271-4 | 0 | 0 | 0 | 0 | 0 |
| SPARC | P09486 | 295875.06 | 436366.8 | 345650.34 | 0 | 329757.22 |
| SPART | Q8N0X7 | 0 | 1128289.1 | 0 | 0 | 0 |
| SPAST | Q9UBP0-2 | 0 | 0 | 0 | 0 | 0 |
| SPATA5 | Q8NB90-2 | 0 | 0 | 0 | 0 | 0 |
| SPATA8 | Q6RVD6 | 0 | 0 | 0 | 0 | 0 |
| SPATS2 | Q86XZ4 | 0 | 0 | 0 | 0 | 0 |
| SPATS2L | Q9NUQ6-3 | 155490.99 | 56807.43 | 163904.246 | 38436.69 | 169795.58 |
| SPC24 | Q8NBT2 | 0 | 0 | 0 | 0 | 0 |
| SPC25 | Q9HBM1 | 0 | 0 | 0 | 0 | 0 |
| SPCS1 | Q9Y6A9 | 0 | 0 | 0 | 0 | 0 |
| SPCS2 | Q15005 | 148905.355 | 51525.87 | 42437.273 | 76506.9 | 0 |
| SPCS3 | P61009 | 0 | 0 | 0 | 0 | 0 |
| SPECC1L | Q69YQ0-2 | 0 | 0 | 0 | 0 | 0 |
| SPEG | Q15772-1 | 0 | 39349.26 | 66007.4 | 81622.47 | 66488.54 |
| SPG21 | Q9NZD8-2 | 0 | 0 | 0 | 0 | 0 |
| SPG7 | Q9UQ90-2 | 0 | 0 | 0 | 0 | 0 |
| SPHKAP | Q2M3C7-2 | 0 | 0 | 0 | 0 | 0 |
| SPIN1 | Q9Y657 | 112818.83 | 0 | 0 | 0 | 0 |
| SPIN3 | Q5JUX0 | 0 | 0 | 0 | 0 | 0 |
| SPINDOC | Q9BUA3 | 0 | 0 | 0 | 0 | 0 |
| SPNS1 | Q9H2V7-2 | 0 | 0 | 0 | 0 | 0 |
| SPP1 | P10451-4 | 0 | 408803.12 | 0 | 0 | 0 |
| SPP1 | P10451-5 | 0 | 408803.12 | 0 | 0 | 0 |
| SPR | P35270 | 0 | 0 | 0 | 0 | 0 |
| SPRYD4 | Q8WW59 | 0 | 0 | 0 | 0 | 0 |
| SPTA1 | P02549-2 | 161084.886 | 47325.656 | 38394.355 | 18836.822 | 56804.402 |
| SPTAN1 | Q13813-2 | 1365792 | 1590962.6 | 1571302.2 | 1490897.2 | 970483.94 |
| SPTAN1 | Q13813-3 | 1544111.136 | 1784204.844 | 1752465.44 | 1682135.21 | 1100971.35 |
| SPTB | P11277-2 | 280187.852 | 78426.424 | 527230.723 | 486785.475 | 379204.566 |
| SPTBN1 | Q01082 | 1048587.39 | 1111914.89 | 918289.233 | 542083.3 | 690547.915 |
| SPTBN2 | O15020-2 | 385202.52 | 44903.797 | 293078.62 | 0 | 167558.12 |
| SPTLC1 | O15269 | 151588.28 | 43806.254 | 157651.53 | 0 | 64092.766 |
| SPTLC2 | O15270 | 0 | 0 | 0 | 0 | 0 |
| SQOR | Q9Y6N5 | 0 | 0 | 0 | 0 | 0 |

| Gene | ID | s3_32 | s3_33 | s4_41 | s4_42 | s4_43 |
|---|---|---|---|---|---|---|
| SQSTM1 | Q13501 | 0 | 0 | 0 | 0 | 0 |
| SRC | P12931-2 | 0 | 0 | 0 | 0 | 0 |
| SREK1 | Q8WXA9-2 | 152640.05 | 295909.62 | 0 | 0 | 148471.19 |
| SRGAP2 | O75044 | 0 | 0 | 0 | 0 | 0 |
| SRGAP3 | O43295-2 | 8998.061 | 0 | 0 | 0 | 0 |
| SRI | P30626-2 | 0 | 959000.98 | 0 | 0 | 96641.305 |
| SRL | Q86TD4 | 1405169.1 | 1060870 | 3612171.545 | 3850364.27 | 1622406.47 |
| SRM | P19623 | 298974.66 | 437867.78 | 362725.88 | 311441.38 | 411152.72 |
| SRP14 | P37108 | 1744628.1 | 0 | 2301233 | 3415523.5 | 1343456.6 |
| SRP19 | P09132 | 166018.34 | 0 | 198253.23 | 0 | 298095.78 |
| SRP54 | P61011 | 160209.02 | 0 | 165593.39 | 0 | 163516.11 |
| SRP68 | Q9UHB9-4 | 373003.7 | 304534.55 | 479914.12 | 0 | 421285.56 |
| SRP68 | Q9UHB9-2 | 0 | 0 | 0 | 0 | 0 |
| SRP72 | O76094 | 123462.83 | 212434.12 | 0 | 0 | 150929.23 |
| SRP9 | P49458 | 0 | 0 | 0 | 0 | 0 |
| SRPK1 | Q96SB4-3 | 0 | 0 | 0 | 0 | 0 |
| SRPK2 | P78362-2 | 0 | 0 | 0 | 0 | 0 |
| SRPRA | P08240-2 | 0 | 0 | 0 | 0 | 104461.78 |
| SRPRB | Q9Y5M8 | 0 | 341206.897 | 0 | 25992.451 | 0 |
| SRPX | P78539-2 | 0 | 0 | 0 | 0 | 0 |
| SRPX2 | O60687 | 0 | 50988.98 | 0 | 0 | 0 |
| SRR | Q9GZT4 | 167388.28 | 0 | 0 | 42077.594 | 144943.3 |
| SRRM1 | Q8IYB3-2 | 314681.78 | 123380.63 | 319033.3 | 304035.75 | 327783.4 |
| SRRM2 | Q9UQ35 | 29687.484 | 461715.47 | 0 | 0 | 28311.027 |
| SRRT | Q9BXP5-2 | 331280.25 | 472949.4 | 294836.97 | 0 | 263294.12 |
| SRSF1 | Q07955 | 0 | 982782.3 | 0 | 0 | 0 |
| SRSF10 | O75494-2 | 813196.56 | 622478.495 | 691683.44 | 311876.88 | 843819.56 |
| SRSF11 | Q05519-2 | 185076.23 | 876437.8 | 172482.72 | 312014.44 | 0 |
| SRSF12 | Q8WXF0 | 0 | 0 | 0 | 0 | 0 |
| SRSF2 | Q01130-2 | 76882.34 | 550856.8 | 0 | 170002.1 | 0 |
| SRSF3 | P84103-2 | 1062212.164 | 4552129.31 | 1345913.8 | 1424064.5 | 492824.72 |
| SRSF4 | Q08170 | 0 | 0 | 0 | 0 | 0 |
| SRSF5 | Q13243 | 365602.12 | 0 | 270811.88 | 0 | 214419.58 |
| SRSF6 | Q13247-3 | 0 | 0 | 0 | 0 | 0 |
| SRSF7 | Q16629-2 | 959822.78 | 3829399.72 | 951289.6 | 1631104.9 | 387334.66 |
| SRSF9 | Q13242 | 0 | 0 | 0 | 0 | 0 |
| SS18 | Q15532-2 | 0 | 0 | 0 | 0 | 0 |
| SSB | P05455 | 852810.56 | 1627850.8 | 1007693.9 | 1193629 | 792353.6 |
| SSBP1 | Q04837 | 767855.44 | 494612.62 | 760162.8 | 852010.6 | 653774.5 |
| SSBP2 | P81877-2 | 0 | 0 | 0 | 0 | 0 |
| SSBP2 | P81877-4 | 0 | 0 | 0 | 0 | 0 |
| SSBP3 | Q9BWW4-2 | 0 | 0 | 0 | 0 | 0 |
| SSC5D | A1L4H1 | 0 | 0 | 4770577 | 0 | 3822899.8 |

| Gene | ID | s3_32 | s3_33 | s4_41 | s4_42 | s4_43 |
| --- | --- | --- | --- | --- | --- | --- |
| SSPN | Q14714-3 | 0 | 0 | 0 | 0 | 0 |
| SSR1 | P43307 | 352264.53 | 184388.477 | 132557.402 | 92860.125 | 108763.74 |
| SSR3 | Q9UNL2-2 | 0 | 0 | 0 | 60438.004 | 0 |
| SSR4 | P51571 | 443815.544 | 385412.62 | 0 | 50697.84 | 178670.81 |
| SSRP1 | Q08945 | 416231.62 | 512944.25 | 432093.34 | 0 | 356663.9 |
| SSU72 | Q9NP77 | 0 | 0 | 0 | 0 | 0 |
| ST13 | P50502 | 154735.94 | 277256.22 | 231422.14 | 846298.5 | 136979.44 |
| STAB1 | Q9NY15 | 0 | 0 | 0 | 0 | 0 |
| STAC3 | Q96MF2-2 | 0 | 0 | 0 | 0 | 0 |
| STAC3 | Q96MF2 | 0 | 0 | 0 | 0 | 0 |
| STAG1 | Q8WVM7-2 | 0 | 0 | 0 | 0 | 0 |
| STAG2 | Q8N3U4-2 | 0 | 0 | 0 | 0 | 0 |
| STAM | Q92783-2 | 0 | 66269.28 | 0 | 59153.348 | 40748.25 |
| STAM2 | O75886 | 0 | 0 | 0 | 0 | 0 |
| STAMBP | O95630 | 0 | 0 | 0 | 0 | 0 |
| STARD3 | Q14849-2 | 0 | 0 | 0 | 0 | 0 |
| STARD7 | Q9NQZ5 | 0 | 0 | 0 | 0 | 0 |
| STAT1 | P42224 | 0 | 0 | 0 | 0 | 0 |
| STAT3 | P40763-2 | 172478.98 | 33290.24 | 175002.58 | 0 | 106758.92 |
| STAT5A | P42229-2 | 0 | 0 | 0 | 0 | 0 |
| STAT6 | P42226 | 0 | 0 | 0 | 0 | 0 |
| STATH | P02808 | 0 | 0 | 0 | 0 | 1734284.5 |
| STAU1 | O95793-2 | 0 | 0 | 0 | 0 | 0 |
| STAU2 | Q9NUL3-2 | 0 | 0 | 0 | 0 | 0 |
| STBD1 | O95210 | 28131.873 | 0 | 35581.945 | 0 | 0 |
| STEAP3 | Q658P3-2 | 0 | 0 | 0 | 0 | 0 |
| STEAP4 | Q687X5-2 | 0 | 0 | 0 | 0 | 0 |
| STIM1 | Q13586-2 | 0 | 0 | 67091.516 | 116724.74 | 67100.75 |
| STIM2 | Q9P246-2 | 0 | 0 | 0 | 0 | 0 |
| STING1 | Q86WV6 | 0 | 26448.375 | 44752.137 | 0 | 0 |
| STIP1 | P31948-2 | 1398334.4 | 712230.56 | 1338330.566 | 1529161.6 | 1325205.6 |
| STK10 | O94804 | 0 | 0 | 0 | 0 | 0 |
| STK11IP | Q8N1F8 | 0 | 0 | 0 | 0 | 0 |
| STK24 | Q9Y6E0-2 | 0 | 0 | 0 | 0 | 0 |
| STK25 | O00506 | 0 | 0 | 0 | 0 | 0 |
| STK25 | O00506-2 | 0 | 0 | 0 | 0 | 0 |
| STK26 | Q9P289 | 162919.31 | 0 | 154931.27 | 0 | 0 |
| STK3 | Q13188-2 | 0 | 0 | 0 | 0 | 0 |
| STK38 | Q15208 | 0 | 0 | 0 | 0 | 0 |
| STK38L | Q9Y2H1 | 0 | 0 | 0 | 0 | 0 |
| STK39 | Q9UEW8-2 | 0 | 0 | 0 | 0 | 0 |
| STK4 | Q13043-2 | 57586.402 | 0 | 0 | 0 | 0 |
| STMN1 | P16949-2 | 0 | 0 | 0 | 0 | 0 |

| Gene | ID | s3_32 | s3_33 | s4_41 | s4_42 | s4_43 |
| --- | --- | --- | --- | --- | --- | --- |
| STOM | P27105 | 47486.715 | 42038.473 | 34795.125 | 46348.43 | 0 |
| STOML2 | Q9UJZ1-2 | 0 | 0 | 123796.22 | 0 | 0 |
| STOML2 | Q9UJZ1 | 85529.76 | 95056.914 | 63120.46 | 64830.88 | 72214.805 |
| STON1 | Q9Y6Q2-2 | 0 | 0 | 0 | 0 | 0 |
| STRAP | Q9Y3F4-2 | 167339.2 | 488073.4 | 324381.203 | 309633.962 | 212771.524 |
| STRBP | Q96SI9-2 | 220523.95 | 0 | 196035.42 | 0 | 263821.8 |
| STRIP1 | Q5VSL9-2 | 0 | 0 | 0 | 0 | 0 |
| STRIP1 | Q5VSL9 | 0 | 20871.9 | 0 | 35524.434 | 0 |
| STRN | O43815 | 44824.07 | 45442.21 | 99572.67 | 41127.81 | 72247.32 |
| STRN3 | Q13033-2 | 62637.914 | 365236.465 | 0 | 48062.29 | 0 |
| STRN4 | Q9NRL3-3 | 0 | 0 | 0 | 0 | 0 |
| STS | P08842 | 0 | 0 | 0 | 0 | 0 |
| STT3A | P46977 | 70825.484 | 88745.01 | 69486.99 | 69935.65 | 0 |
| STT3B | Q8TCJ2 | 13351.171 | 10816.108 | 0 | 86485.31 | 0 |
| STUB1 | Q9UNE7 | 0 | 0 | 0 | 0 | 0 |
| STX12 | Q86Y82 | 105622.38 | 0 | 0 | 0 | 0 |
| STX16 | O14662-2 | 0 | 0 | 0 | 0 | 0 |
| STX18 | Q9P2W9 | 31010.908 | 30970.842 | 0 | 0 | 0 |
| STX2 | P32856-2 | 0 | 0 | 0 | 0 | 0 |
| STX4 | Q12846-2 | 0 | 0 | 0 | 0 | 0 |
| STX5 | Q13190-2 | 0 | 0 | 0 | 0 | 0 |
| STX7 | O15400-2 | 298476.6 | 47258.12 | 30858.988 | 0 | 0 |
| STX8 | Q9UNK0 | 27089.793 | 26608.062 | 0 | 0 | 0 |
| STXBP1 | P61764-2 | 152441.83 | 0 | 0 | 0 | 0 |
| STXBP3 | O00186 | 82734.01 | 0 | 0 | 0 | 81876.516 |
| STYX | Q8WUJ0 | 0 | 0 | 0 | 0 | 0 |
| SUB1 | P53999 | 0 | 0 | 0 | 0 | 0 |
| SUCLA2 | Q9P2R7-2 | 128544.4 | 0 | 195934.31 | 276592.97 | 129818.99 |
| SUCLG1 | P53597 | 315387.47 | 194764.61 | 592457.6 | 631494.8 | 340668.53 |
| SUCLG2 | Q96I99 | 152769.52 | 395517.22 | 205336.08 | 383167.75 | 208230.23 |
| SUDS3 | Q9H7L9 | 0 | 0 | 0 | 0 | 0 |
| SUFU | Q9UMX1 | 0 | 0 | 0 | 0 | 0 |
| SUGP2 | Q8IX01-3 | 0 | 0 | 0 | 0 | 0 |
| SUGP2 | Q8IX01 | 65130.266 | 59708.93 | 58089.86 | 0 | 0 |
| SUGP2 | Q8IX01-4 | 0 | 0 | 0 | 0 | 0 |
| SUGT1 | Q9Y2Z0-2 | 140736.9 | 594358.25 | 0 | 0 | 0 |
| SULF1 | Q8IWU6 | 0 | 0 | 0 | 0 | 0 |
| SULF2 | Q8IWU5-2 | 0 | 0 | 0 | 0 | 0 |
| SULT1A1 | P50225 | 0 | 0 | 74548.68 | 0 | 0 |
| SULT1B1 | O43704 | 0 | 0 | 0 | 0 | 0 |
| SULT1E1 | P49888 | 175299.45 | 149456.31 | 94364.9 | 0 | 130889.805 |
| SULT2B1 | O00204-2 | 0 | 0 | 0 | 0 | 0 |
| SUMF2 | Q8NBJ7-2 | 0 | 0 | 0 | 0 | 0 |

| Gene | ID | s3_32 | s3_33 | s4_41 | s4_42 | s4_43 |
| --- | --- | --- | --- | --- | --- | --- |
| SUMO1 | P63165 | 0 | 0 | 0 | 0 | 0 |
| SUMO3 | P55854-2 | 0 | 0 | 0 | 0 | 0 |
| SUN1 | O94901-5 | 0 | 0 | 44342.55 | 49624.594 | 0 |
| SUN1 | O94901-8 | 78999.62 | 51269.152 | 114393.36 | 93440.56 | 67871.79 |
| SUN2 | Q9UH99-2 | 0 | 0 | 0 | 0 | 0 |
| SUN2 | Q9UH99 | 61750.66 | 62098.746 | 60665.426 | 53035.85 | 46577.02 |
| SUOX | P51687 | 0 | 0 | 0 | 0 | 0 |
| SUPT16H | Q9Y5B9 | 342390.88 | 408202 | 244931.28 | 0 | 266656.34 |
| SUPT4H1 | P63272 | 0 | 0 | 0 | 0 | 0 |
| SUPT5H | O00267 | 146362.12 | 0 | 95450.62 | 160585.28 | 104111.14 |
| SUPT6H | Q7KZ85 | 130205.05 | 0 | 117742.26 | 0 | 116898.48 |
| SUPV3L1 | Q8IYB8 | 0 | 0 | 0 | 0 | 0 |
| SURF1 | Q15526 | 0 | 0 | 0 | 0 | 0 |
| SURF4 | O15260-2 | 309504.77 | 97072 | 218957.79 | 53392.414 | 193507.89 |
| SUZ12 | Q15022 | 0 | 0 | 0 | 0 | 0 |
| SVEP1 | Q4LDE5 | 0 | 0 | 0 | 0 | 0 |
| SVIL | O95425-3 | 213762.92 | 0 | 0 | 30580.822 | 226284.52 |
| SVIL | O95425 | 80440.4 | 70143.62 | 99771.78 | 107104.78 | 117185.31 |
| SWAP70 | Q9UH65 | 0 | 0 | 0 | 0 | 67316.35 |
| SYAP1 | Q96A49 | 0 | 0 | 0 | 0 | 0 |
| SYF2 | O95926-2 | 0 | 0 | 0 | 0 | 0 |
| SYMPK | Q92797 | 38560.59 | 32180.47 | 0 | 0 | 0 |
| SYNC | Q9H7C4 | 0 | 0 | 0 | 58246.223 | 65140.246 |
| SYNCRIP | O60506 | 459461.3 | 1050188.1 | 547705.1 | 762925.56 | 432806.6 |
| SYNCRIP | O60506-3 | 0 | 0 | 0 | 0 | 0 |
| SYNE1 | Q8NF91 | 44430.086 | 38263.258 | 307311.517 | 105148.898 | 205442.229 |
| SYNE2 | Q8WXH0-2 | 40970.895 | 27143.033 | 37198.99 | 13694.53 | 0 |
| SYNE3 | Q6ZMZ3-2 | 0 | 0 | 0 | 0 | 0 |
| SYNJ2BP | P57105 | 74253.36 | 89884.555 | 86659.84 | 73533.48 | 86441.1 |
| SYNM | O15061-2 | 163831.12 | 88492.164 | 387565.02 | 366554.67 | 406504.86 |
| SYNM | O15061 | 81889.14 | 94408.29 | 233562.28 | 328102.44 | 295622.1 |
| SYNPO | Q8N3V7 | 75532.766 | 84333.43 | 0 | 74324.3 | 56290.48 |
| SYNPO | Q8N3V7-2 | 75719.57 | 84473.42 | 0 | 74488.695 | 56414.984 |
| SYNPO2 | Q9UMS6-5 | 0 | 0 | 0 | 0 | 0 |
| SYNPO2 | Q9UMS6 | 148563.06 | 107329.85 | 70918.125 | 156812.206 | 93066.24 |
| SYNPO2 | Q9UMS6-2 | 140390.52 | 102278.2 | 65091.92 | 110547.12 | 87865.97 |
| SYNPO2L | Q9H987 | 147739.23 | 117461.56 | 121662.46 | 180760.294 | 123392.414 |
| SYNPO2L | Q9H987-2 | 145299.08 | 125650.54 | 122658.81 | 130997.95 | 122847.4 |
| SYNRG | Q9UMZ2-3 | 0 | 0 | 0 | 0 | 0 |
| SYNRG | Q9UMZ2-5 | 0 | 0 | 0 | 0 | 0 |
| SYPL1 | Q16563-2 | 0 | 0 | 0 | 0 | 0 |
| SYPL1 | Q16563 | 0 | 0 | 0 | 0 | 0 |
| SYPL2 | Q5VXT5 | 0 | 0 | 180959.88 | 0 | 114853.74 |

| Gene | ID | s3_32 | s3_33 | s4_41 | s4_42 | s4_43 |
|---|---|---|---|---|---|---|
| SYPL2 | Q5VXT5-2 | 0 | 0 | 0 | 0 | 0 |
| SYT7 | O43581-3 | 0 | 0 | 0 | 0 | 0 |
| SYVN1 | Q86TM6-2 | 0 | 0 | 35719.18 | 0 | 0 |
| TAB1 | Q15750 | 0 | 0 | 0 | 0 | 0 |
| TAB1 | Q15750-2 | 0 | 0 | 0 | 0 | 0 |
| TAB2 | Q9NYJ8-2 | 0 | 27351.627 | 0 | 0 | 0 |
| TACC1 | O75410-2 | 0 | 0 | 0 | 0 | 0 |
| TACC2 | O95359-3 | 0 | 0 | 0 | 0 | 0 |
| TACC2 | O95359 | 0 | 0 | 0 | 70587.25 | 68440.9 |
| TACO1 | Q9BSH4 | 0 | 0 | 0 | 0 | 0 |
| TACSTD2 | P09758 | 0 | 0 | 0 | 0 | 0 |
| TAF10 | Q12962 | 0 | 0 | 0 | 0 | 0 |
| TAF15 | Q92804-2 | 0 | 0 | 0 | 0 | 73315.8 |
| TAF4 | O00268 | 0 | 0 | 0 | 0 | 0 |
| TAF5 | Q15542-2 | 0 | 0 | 0 | 0 | 0 |
| TAF6 | P49848-2 | 0 | 0 | 0 | 0 | 0 |
| TAF7 | Q15545 | 0 | 0 | 0 | 0 | 0 |
| TAF9 | Q16594 | 0 | 0 | 0 | 0 | 0 |
| TAGLN | Q01995 | 0 | 0 | 0 | 0 | 109767.516 |
| TAGLN2 | P37802-2 | 204812.33 | 518263.97 | 165295.22 | 490960.56 | 247325.45 |
| TALDO1 | P37837 | 0 | 848771.75 | 0 | 0 | 0 |
| TANC2 | Q9HCD6-2 | 0 | 0 | 0 | 0 | 0 |
| TAOK1 | Q7L7X3-3 | 0 | 0 | 0 | 0 | 0 |
| TAP1 | Q03518 | 0 | 0 | 0 | 0 | 0 |
| TAPT1 | Q6NXT6-2 | 0 | 0 | 0 | 0 | 0 |
| TARDBP | Q13148 | 279384.8 | 394253.18 | 434632.3 | 325488.684 | 214693.9 |
| TARS1 | P26639 | 213087.16 | 0 | 193127.53 | 0 | 200150.4 |
| TARS2 | Q9BW92-2 | 0 | 0 | 0 | 0 | 0 |
| TARS3 | A2RTX5-2 | 182847.56 | 0 | 0 | 0 | 166718.3 |
| TASOR | Q9UK61-3 | 0 | 0 | 0 | 0 | 0 |
| TASOR2 | Q5VWN6-2 | 0 | 0 | 0 | 0 | 0 |
| TATDN1 | Q6P1N9 | 0 | 0 | 180635.64 | 0 | 128672.016 |
| TATDN3 | Q17R31-2 | 0 | 0 | 0 | 0 | 0 |
| TAX1BP3 | O14907 | 0 | 0 | 0 | 0 | 0 |
| TBC1D10B | Q4KMP7 | 0 | 0 | 0 | 0 | 0 |
| TBC1D13 | Q9NVG8 | 0 | 0 | 93085.7 | 0 | 149882.8 |
| TBC1D15 | Q8TC07-2 | 91486.22 | 0 | 0 | 0 | 0 |
| TBC1D17 | Q9HA65-2 | 0 | 0 | 0 | 0 | 0 |
| TBC1D23 | Q9NUY8-2 | 0 | 0 | 0 | 0 | 0 |
| TBC1D24 | Q9ULP9-2 | 0 | 0 | 0 | 0 | 0 |
| TBC1D2B | Q9UPU7 | 0 | 0 | 0 | 0 | 0 |
| TBC1D31 | Q96DN5-2 | 0 | 0 | 0 | 0 | 0 |
| TBC1D4 | O60343-2 | 0 | 0 | 0 | 0 | 0 |

| Gene | ID | s3_32 | s3_33 | s4_41 | s4_42 | s4_43 |
|---|---|---|---|---|---|---|
| TBC1D9B | Q66K14-2 | 0 | 0 | 0 | 0 | 0 |
| TBCA | O75347 | 0 | 279046.34 | 0 | 100720.64 | 0 |
| TBCB | Q99426 | 174297.84 | 0 | 232896.94 | 0 | 283607.75 |
| TBCC | Q15814 | 0 | 0 | 0 | 0 | 0 |
| TBCD | Q9BTW9-4 | 0 | 0 | 0 | 0 | 0 |
| TBCE | Q15813-2 | 0 | 0 | 0 | 0 | 110280.53 |
| TBCEL | Q5QJ74 | 0 | 0 | 0 | 0 | 145571.81 |
| TBL1X | O60907 | 0 | 0 | 0 | 0 | 0 |
| TBL1X | O60907-2 | 0 | 48347.22 | 0 | 0 | 0 |
| TBL1XR1 | Q9BZK7 | 65289.516 | 74866.88 | 49856.594 | 51133.883 | 56932.215 |
| TBL1Y | Q9BQ87 | 0 | 0 | 0 | 0 | 0 |
| TBL2 | Q9Y4P3 | 105877.54 | 107844.704 | 0 | 0 | 0 |
| TBL3 | Q12788 | 0 | 0 | 0 | 0 | 0 |
| TBP | P20226-2 | 0 | 0 | 0 | 0 | 0 |
| TBPL1 | P62380 | 0 | 0 | 0 | 0 | 0 |
| TBRG4 | Q969Z0-2 | 0 | 0 | 0 | 0 | 0 |
| TBX15 | Q96SF7-2 | 0 | 0 | 0 | 0 | 0 |
| TBX15 | Q96SF7 | 0 | 0 | 0 | 0 | 0 |
| TBX18 | O95935 | 0 | 0 | 0 | 0 | 0 |
| TBX21 | Q9UL17 | 0 | 0 | 0 | 0 | 0 |
| TBX3 | O15119-2 | 0 | 0 | 0 | 0 | 0 |
| TBX4 | P57082-2 | 0 | 0 | 0 | 0 | 0 |
| TCAF1 | Q9Y4C2-2 | 244539.97 | 0 | 248961.296 | 0 | 293525.206 |
| TCAP | O15273 | 0 | 0 | 0 | 49449.36 | 0 |
| TCEA1 | P23193 | 0 | 0 | 0 | 0 | 0 |
| TCEA2 | Q15560-2 | 0 | 0 | 0 | 0 | 0 |
| TCEA3 | O75764 | 0 | 0 | 0 | 0 | 0 |
| TCEAL3 | Q969E4 | 0 | 0 | 0 | 0 | 0 |
| TCEAL5 | Q5H9L2 | 0 | 0 | 0 | 0 | 0 |
| TCERG1 | O14776-2 | 0 | 417472.18 | 0 | 0 | 0 |
| TCF12 | Q99081-3 | 0 | 0 | 0 | 0 | 0 |
| TCF12 | Q99081-2 | 0 | 0 | 0 | 0 | 0 |
| TCF20 | Q9UGU0-2 | 0 | 0 | 0 | 0 | 0 |
| TCF25 | Q9BQ70 | 0 | 0 | 0 | 0 | 0 |
| TCF3 | P15923-2 | 0 | 0 | 0 | 0 | 0 |
| TCF4 | P15884-12 | 0 | 0 | 0 | 0 | 0 |
| TCF4 | P15884-10 | 0 | 0 | 0 | 0 | 0 |
| TCF7L1 | Q9HCS4 | 0 | 0 | 0 | 0 | 0 |
| TCF7L2 | Q9NQB0-16 | 0 | 0 | 0 | 0 | 0 |
| TCOF1 | Q13428-2 | 0 | 0 | 0 | 0 | 0 |
| TCP1 | P17987 | 1451966.902 | 1013503.85 | 1635029.064 | 1068277.224 | 1597383.2 |
| TCTN2 | Q96GX1-2 | 0 | 0 | 0 | 0 | 0 |
| TDP2 | O95551-2 | 0 | 0 | 0 | 0 | 0 |

| Gene | ID | s3_32 | s3_33 | s4_41 | s4_42 | s4_43 |
|---|---|---|---|---|---|---|
| TDRD3 | Q9H7E2-2 | 0 | 0 | 0 | 0 | 0 |
| TEAD1 | P28347 | 0 | 0 | 0 | 0 | 0 |
| TEAD2 | Q15562-2 | 0 | 0 | 0 | 0 | 0 |
| TEAD3 | Q99594 | 0 | 0 | 0 | 0 | 0 |
| TECR | Q9NZ01 | 0 | 43090.805 | 0 | 65040.84 | 0 |
| TECRL | Q5HYJ1 | 0 | 0 | 0 | 0 | 0 |
| TELO2 | Q9Y4R8 | 0 | 0 | 0 | 0 | 0 |
| TENM3 | Q9P273 | 0 | 0 | 0 | 0 | 0 |
| TENM4 | Q6N022 | 0 | 0 | 0 | 0 | 0 |
| TERF2 | Q15554 | 0 | 0 | 0 | 0 | 0 |
| TERF2IP | Q9NYB0 | 0 | 0 | 0 | 0 | 0 |
| TES | Q9UGI8 | 0 | 606032.5 | 0 | 0 | 0 |
| TES | Q9UGI8-2 | 0 | 54850.66 | 0 | 0 | 0 |
| TEX10 | Q9NXF1-2 | 36437.67 | 33553.168 | 39736.668 | 27973.473 | 0 |
| TEX264 | Q9Y6I9 | 0 | 0 | 0 | 0 | 0 |
| TEX35 | Q5T0J7 | 0 | 0 | 0 | 0 | 0 |
| TF | P02787 | 1475912.4 | 1192092.6 | 1488562.6 | 3651823 | 1054383.1 |
| TFAM | Q00059 | 0 | 0 | 0 | 0 | 0 |
| TFAP2A | P05549-5 | 0 | 0 | 0 | 0 | 0 |
| TFAP4 | Q01664 | 0 | 0 | 0 | 0 | 0 |
| TFCP2 | Q12800-4 | 103301.88 | 0 | 0 | 0 | 104944.945 |
| TFCP2 | Q12800-2 | 0 | 45454.41 | 0 | 0 | 0 |
| TFDP1 | Q14186-2 | 0 | 0 | 0 | 0 | 0 |
| TFG | Q92734-2 | 328658.384 | 987683.6 | 304733.32 | 83666.23 | 256033.13 |
| TFRC | P02786 | 10006.411 | 161034.355 | 0 | 37023.25 | 0 |
| TGFB1I1 | O43294 | 0 | 0 | 53689.637 | 73384.6 | 91791.37 |
| TGFB2 | P61812-2 | 0 | 0 | 0 | 0 | 0 |
| TGFBI | Q15582 | 462586.68 | 629839.53 | 374082.8 | 456533.453 | 398125.5 |
| TGM1 | P22735 | 0 | 0 | 0 | 0 | 0 |
| TGM1 | P22735-2 | 0 | 0 | 0 | 0 | 0 |
| TGM2 | P21980 | 235714.89 | 452171.5 | 86631 | 88044.41 | 93482.18 |
| TGM3 | Q08188 | 0 | 0 | 0 | 0 | 66590.74 |
| THAP11 | Q96EK4 | 0 | 0 | 0 | 0 | 0 |
| THAP4 | Q8WY91-2 | 0 | 0 | 0 | 0 | 41651.19 |
| THBS1 | P07996 | 441625.16 | 1558728.97 | 0 | 0 | 246037.66 |
| THBS2 | P35442 | 0 | 0 | 0 | 0 | 0 |
| THBS3 | P49746 | 123011.01 | 48006.555 | 0 | 0 | 0 |
| THBS4 | P35443 | 429889.787 | 466389.22 | 229522.244 | 368406.716 | 303376.84 |
| THEM6 | Q8WUY1 | 0 | 0 | 0 | 0 | 0 |
| THG1L | Q9NWX6 | 0 | 0 | 0 | 0 | 0 |
| THNSL1 | Q8IYQ7 | 0 | 0 | 0 | 0 | 0 |
| THOC1 | Q96FV9 | 0 | 0 | 0 | 0 | 0 |
| THOC2 | Q8NI27 | 0 | 0 | 0 | 0 | 0 |

| Gene | ID | s3_32 | s3_33 | s4_41 | s4_42 | s4_43 |
|---|---|---|---|---|---|---|
| THOC3 | Q96J01 | 0 | 0 | 0 | 0 | 0 |
| THOC5 | Q13769 | 0 | 0 | 0 | 0 | 0 |
| THOC6 | Q86W42 | 81607.305 | 0 | 0 | 0 | 0 |
| THOC6 | Q86W42-3 | 0 | 42534.43 | 0 | 0 | 0 |
| THOC7 | Q6I9Y2 | 0 | 0 | 0 | 0 | 0 |
| THOP1 | P52888 | 90483.33 | 0 | 182478.34 | 162005.53 | 96017.22 |
| THRAP3 | Q9Y2W1 | 0 | 371277.44 | 0 | 0 | 0 |
| THSD4 | Q6ZMP0 | 0 | 0 | 0 | 0 | 0 |
| THSD4 | Q6ZMP0-4 | 0 | 147912 | 0 | 0 | 0 |
| THUMPD1 | Q9NXG2 | 132329.45 | 0 | 0 | 0 | 88464.49 |
| THUMPD3 | Q9BV44 | 0 | 0 | 0 | 0 | 0 |
| THY1 | P04216 | 236689.62 | 747596.1 | 0 | 67511.63 | 175387.8 |
| THYN1 | Q9P016 | 0 | 0 | 0 | 0 | 0 |
| TIA1 | P31483 | 112361.59 | 505966.56 | 0 | 0 | 130322.3 |
| TIA1 | P31483-2 | 158813.78 | 665124.8 | 0 | 0 | 181691.03 |
| TIAL1 | Q01085-2 | 191064.05 | 641712.06 | 0 | 0 | 183937.6 |
| TICAM2 | Q86XR7-2 | 328080.54 | 820941.793 | 145238.13 | 105400.97 | 376192.27 |
| TIGAR | Q9NQ88 | 0 | 0 | 0 | 0 | 0 |
| TIMM13 | Q9Y5L4 | 0 | 0 | 0 | 0 | 0 |
| TIMM17B | O60830-2 | 0 | 53303.984 | 0 | 0 | 0 |
| TIMM21 | Q9BVV7 | 0 | 0 | 0 | 0 | 0 |
| TIMM22 | Q9Y584 | 0 | 0 | 0 | 0 | 0 |
| TIMM23 | O14925 | 55785.17 | 56613.7 | 0 | 0 | 0 |
| TIMM44 | O43615 | 0 | 0 | 0 | 0 | 0 |
| TIMM50 | Q3ZCQ8-2 | 73187.766 | 69546.45 | 0 | 0 | 0 |
| TIMM8A | O60220 | 0 | 0 | 0 | 0 | 0 |
| TIMMDC1 | Q9NPL8 | 0 | 0 | 0 | 0 | 0 |
| TIMP2 | P16035 | 75805.35 | 0 | 0 | 0 | 100514.266 |
| TINAGL1 | Q9GZM7 | 0 | 0 | 0 | 0 | 0 |
| TIPRL | O75663 | 194055.44 | 0 | 241267.34 | 0 | 315911.103 |
| TIPRL | O75663-2 | 0 | 0 | 0 | 0 | 0 |
| TJAP1 | Q5JTD0-2 | 0 | 0 | 0 | 0 | 0 |
| TJP1 | Q07157-2 | 162242.836 | 54491.094 | 158900.707 | 49994.03 | 46979.047 |
| TKFC | Q3LXA3 | 90239.59 | 0 | 0 | 0 | 106129.82 |
| TKT | P29401-2 | 767364.56 | 1456764.2 | 712047.9 | 564743.44 | 594683.3 |
| TLDC2 | A0PJX2 | 0 | 0 | 0 | 0 | 0 |
| TLE1 | Q04724 | 0 | 0 | 0 | 0 | 0 |
| TLE3 | Q04726-2 | 0 | 0 | 0 | 0 | 0 |
| TLE5 | Q08117-2 | 0 | 0 | 0 | 0 | 0 |
| TLK2 | Q86UE8-2 | 0 | 0 | 0 | 0 | 0 |
| TLN1 | Q9Y490 | 479716.524 | 793927.593 | 454723.21 | 420061.266 | 450551.69 |
| TLN2 | Q9Y4G6 | 401575.849 | 450419.62 | 522153.455 | 486276.013 | 442969.01 |
| TM6SF1 | Q9BZW5 | 0 | 0 | 0 | 0 | 0 |

| Gene | ID | s3_32 | s3_33 | s4_41 | s4_42 | s4_43 |
| --- | --- | --- | --- | --- | --- | --- |
| TM7SF2 | O76062-2 | 0 | 0 | 0 | 0 | 0 |
| TM9SF1 | O15321-2 | 0 | 0 | 0 | 0 | 0 |
| TM9SF2 | Q99805 | 117283.25 | 53822.168 | 46864.47 | 36138.43 | 114456.18 |
| TM9SF3 | Q9HD45 | 0 | 0 | 0 | 43524.387 | 0 |
| TM9SF4 | Q92544 | 0 | 191724.7 | 0 | 0 | 0 |
| TMA16 | Q96EY4 | 0 | 0 | 0 | 0 | 0 |
| TMBIM6 | P55061-2 | 0 | 0 | 0 | 0 | 0 |
| TMCC1 | O94876 | 0 | 0 | 0 | 0 | 0 |
| TMCO1 | Q9UM00-1 | 0 | 0 | 0 | 0 | 0 |
| TMED1 | Q13445 | 0 | 0 | 0 | 0 | 0 |
| TMED10 | P49755 | 407069.254 | 214471.675 | 370132.723 | 159075.134 | 282443.605 |
| TMED2 | Q15363 | 56773.695 | 222663.764 | 171400.415 | 126610.266 | 137069.42 |
| TMED3 | Q9Y3Q3 | 0 | 73954.629 | 50301.832 | 0 | 63776.105 |
| TMED4 | Q7Z7H5-3 | 122095.444 | 152413.147 | 82503.16 | 91689.83 | 85881.76 |
| TMED5 | Q9Y3A6 | 0 | 0 | 0 | 0 | 0 |
| TMED9 | Q9BVK6 | 140980.285 | 145149.244 | 114486.127 | 89607.68 | 175778.64 |
| TMEM101 | Q96IK0 | 0 | 0 | 0 | 0 | 0 |
| TMEM109 | Q9BVC6 | 0 | 0 | 0 | 0 | 0 |
| TMEM11 | P17152 | 0 | 0 | 0 | 0 | 0 |
| TMEM115 | Q12893 | 0 | 0 | 0 | 0 | 0 |
| TMEM119 | Q4V9L6 | 0 | 0 | 0 | 0 | 0 |
| TMEM120A | Q9BXJ8-2 | 0 | 0 | 0 | 0 | 0 |
| TMEM120B | A0PK00 | 0 | 0 | 0 | 0 | 0 |
| TMEM126A | Q9H061 | 0 | 0 | 0 | 0 | 0 |
| TMEM126B | Q8IUX1-2 | 0 | 0 | 0 | 0 | 0 |
| TMEM128 | Q5BJH2 | 0 | 0 | 0 | 0 | 0 |
| TMEM131 | Q92545 | 21850.379 | 27566.129 | 0 | 0 | 0 |
| TMEM143 | Q96AN5 | 0 | 0 | 0 | 0 | 0 |
| TMEM147 | Q9BVK8-2 | 0 | 0 | 0 | 0 | 0 |
| TMEM14C | Q9P0S9 | 0 | 0 | 0 | 0 | 0 |
| TMEM159 | Q96B96-2 | 0 | 0 | 0 | 0 | 0 |
| TMEM165 | Q9HC07 | 0 | 31277.264 | 0 | 0 | 0 |
| TMEM167A | Q8TBQ9 | 0 | 0 | 0 | 0 | 0 |
| TMEM168 | Q9H0V1-2 | 0 | 0 | 0 | 0 | 0 |
| TMEM186 | Q96B77 | 0 | 0 | 0 | 0 | 0 |
| TMEM192 | Q8IY95-2 | 0 | 0 | 0 | 0 | 0 |
| TMEM199 | Q8N511 | 0 | 0 | 0 | 0 | 0 |
| TMEM201 | Q5SNT2-2 | 0 | 0 | 0 | 0 | 0 |
| TMEM205 | Q6UW68 | 0 | 0 | 0 | 0 | 0 |
| TMEM209 | Q96SK2-2 | 0 | 0 | 0 | 0 | 0 |
| TMEM214 | Q6NUQ4-2 | 0 | 0 | 0 | 0 | 0 |
| TMEM230 | Q96A57-2 | 0 | 0 | 0 | 0 | 0 |
| TMEM231 | Q9H6L2-2 | 0 | 0 | 0 | 0 | 0 |

| Gene | ID | s3_32 | s3_33 | s4_41 | s4_42 | s4_43 |
|---|---|---|---|---|---|---|
| TMEM245 | Q9H330 | 0 | 0 | 0 | 0 | 0 |
| TMEM256 | Q8N2U0 | 0 | 0 | 0 | 0 | 0 |
| TMEM260 | Q9NX78 | 0 | 0 | 0 | 0 | 0 |
| TMEM263 | Q8WUH6 | 63911.125 | 51677.027 | 0 | 0 | 0 |
| TMEM30A | Q9NV96 | 0 | 0 | 0 | 0 | 0 |
| TMEM33 | P57088 | 0 | 0 | 0 | 0 | 0 |
| TMEM35A | Q53FP2 | 0 | 0 | 0 | 0 | 0 |
| TMEM38A | Q9H6F2 | 27464.986 | 0 | 60954.023 | 66122.336 | 0 |
| TMEM38B | Q9NVV0 | 0 | 0 | 0 | 0 | 0 |
| TMEM39A | Q9NV64 | 0 | 0 | 0 | 0 | 0 |
| TMEM41B | Q5BJD5 | 0 | 0 | 0 | 0 | 0 |
| TMEM43 | Q9BTV4 | 647311.47 | 265389.94 | 622520.75 | 412378.7 | 441431.87 |
| TMEM59L | Q9UK28 | 0 | 0 | 0 | 0 | 0 |
| TMEM65 | Q6PI78 | 0 | 0 | 0 | 0 | 0 |
| TMEM68 | Q96MH6 | 0 | 0 | 0 | 0 | 0 |
| TMEM70 | Q9BUB7-2 | 0 | 0 | 0 | 0 | 0 |
| TMEM9 | Q9P0T7 | 0 | 0 | 0 | 0 | 0 |
| TMLHE | Q9NVH6-2 | 0 | 0 | 102377.88 | 0 | 0 |
| TMOD1 | P28289 | 744955.586 | 58099.06 | 1866892.455 | 1739284.27 | 1296564.634 |
| TMOD2 | Q9NZR1 | 62346.48 | 0 | 0 | 0 | 0 |
| TMOD3 | Q9NYL9 | 221076.47 | 572442.1 | 0 | 0 | 206766.58 |
| TMOD4 | Q9NZQ9 | 0 | 354908.2 | 179276.56 | 258975.62 | 168937.77 |
| TMPO | P42166 | 966761.13 | 1081857.38 | 1038627.99 | 715853.966 | 894721.894 |
| TMPO | P42167 | 990933.97 | 899287.305 | 1044711.36 | 686045.935 | 892065.654 |
| TMPPE | Q6ZT21-2 | 0 | 0 | 0 | 0 | 0 |
| TMSB10 | P63313 | 0 | 0 | 0 | 0 | 0 |
| TMSB15A | P0CG34 | 0 | 0 | 0 | 0 | 0 |
| TMSB4X | P62328 | 0 | 0 | 0 | 0 | 53170.05 |
| TMTC3 | Q6ZXV5-2 | 27229.61 | 32217.225 | 0 | 0 | 0 |
| TMUB1 | Q9BVT8 | 0 | 0 | 0 | 0 | 0 |
| TMUB2 | Q71RG4-2 | 0 | 0 | 0 | 0 | 0 |
| TMX1 | Q9H3N1 | 0 | 0 | 0 | 0 | 0 |
| TMX2 | Q9Y320 | 0 | 0 | 0 | 0 | 0 |
| TMX3 | Q96JJ7 | 0 | 0 | 0 | 0 | 0 |
| TMX4 | Q9H1E5 | 0 | 0 | 78144.89 | 0 | 67444.69 |
| TNC | P24821-2 | 0 | 298098.3 | 0 | 0 | 0 |
| TNC | P24821 | 115080.547 | 452305.44 | 110063.4 | 0 | 83754.08 |
| TNC | P24821-4 | 115080.227 | 453124.436 | 108601.5 | 0 | 83752.16 |
| TNFAIP8 | O95379-2 | 56028.707 | 0 | 0 | 0 | 0 |
| TNIK | Q9UKE5-3 | 0 | 71619.195 | 62687.63 | 58355.867 | 93578.66 |
| TNIP1 | Q15025-2 | 0 | 0 | 0 | 0 | 0 |
| TNKS1BP1 | Q9C0C2 | 198501.365 | 46447.723 | 0 | 57795.902 | 169414.935 |
| TNMD | Q9H2S6-2 | 0 | 0 | 0 | 0 | 0 |

| Gene | ID | s3_32 | s3_33 | s4_41 | s4_42 | s4_43 |
| --- | --- | --- | --- | --- | --- | --- |
| TNMD | Q9H2S6-3 | 181128.14 | 212037.6 | 75160.62 | 84243.016 | 90593.55 |
| TNN | Q9UQP3 | 0 | 0 | 0 | 0 | 0 |
| TNNC1 | P63316 | 3628298 | 4191438 | 2594284.2 | 3024119.8 | 3362001.5 |
| TNNC2 | P02585 | 12476920 | 4829067.5 | 25113299.6 | 52941650.61 | 16795930.5 |
| TNNI1 | P19237 | 1231770.85 | 3078451.634 | 1480924.68 | 1452483.534 | 1229416.99 |
| TNNI2 | P48788-2 | 1939814.714 | 1724034.584 | 5968106.37 | 8153785.366 | 3611631.034 |
| TNNT1 | P13805-2 | 852392.255 | 1663970.2 | 1374187.45 | 723066.06 | 672944.5 |
| TNNT2 | P45379-10 | 1006510.06 | 418402.44 | 1665472.88 | 1726048.56 | 1149584.9 |
| TNNT3 | P45378-2 | 5588544.81 | 6854007.3 | 12050795.98 | 14824216.84 | 23548727.08 |
| TNNT3 | P45378-4 | 5767813.64 | 6854006.7 | 15530534.14 | 24504391.48 | 24925313.05 |
| TNNT3 | P45378-5 | 5399547.5 | 6787362.5 | 11651196 | 14620384 | 23643508 |
| TNNT3 | P45378-6 | 5494136.497 | 6854007.56 | 11954175.45 | 14856876.46 | 23801187.7 |
| TNPO1 | Q92973-2 | 270076.53 | 228632.712 | 193227.796 | 80775.125 | 168362.95 |
| TNPO2 | O14787-2 | 165508.19 | 0 | 172915.22 | 60886.867 | 164770.47 |
| TNPO3 | Q9Y5L0-3 | 0 | 0 | 0 | 0 | 0 |
| TNPO3 | Q9Y5L0-1 | 0 | 0 | 0 | 0 | 0 |
| TNRC6B | Q9UPQ9-1 | 0 | 0 | 0 | 0 | 0 |
| TNRC6C | Q9HCJ0-2 | 0 | 0 | 0 | 0 | 0 |
| TNS1 | Q9HBL0 | 0 | 30748.514 | 42584.387 | 53526.348 | 48652.78 |
| TNS2 | Q63HR2-4 | 0 | 61459.04 | 0 | 0 | 0 |
| TNS2 | Q63HR2-2 | 0 | 0 | 0 | 0 | 0 |
| TNS3 | Q68CZ2 | 0 | 61096.305 | 0 | 0 | 0 |
| TNXB | P22105-1 | 322769.316 | 125894.293 | 245008.724 | 347635.1 | 211124.165 |
| TOLLIP | Q9H0E2 | 0 | 0 | 0 | 0 | 54883.49 |
| TOM1 | O60784 | 114485.07 | 0 | 171325.31 | 0 | 157261.44 |
| TOM1 | O60784-2 | 0 | 35130.633 | 0 | 0 | 0 |
| TOM1L2 | Q6ZVM7-3 | 0 | 0 | 0 | 0 | 681119.44 |
| TOMM20 | Q15388 | 0 | 0 | 0 | 0 | 0 |
| TOMM22 | Q9NS69 | 270644 | 261146.44 | 127801.37 | 99391.29 | 101773.85 |
| TOMM34 | Q15785 | 115607.4 | 0 | 0 | 0 | 0 |
| TOMM40 | O96008-2 | 0 | 0 | 0 | 0 | 0 |
| TOMM40 | O96008 | 98849 | 162284.598 | 154988.97 | 92430.12 | 107285.16 |
| TOMM40L | Q969M1-2 | 0 | 0 | 0 | 0 | 0 |
| TOMM6 | Q96B49 | 80441.234 | 81165.27 | 82734.1 | 68464.36 | 0 |
| TOMM7 | Q9P0U1 | 0 | 44141.81 | 0 | 0 | 0 |
| TOMM70 | O94826 | 251104.37 | 600408.42 | 270369.294 | 63401.11 | 232604.654 |
| TONSL | Q96HA7-2 | 0 | 0 | 0 | 0 | 0 |
| TOP1 | P11387 | 97947.4 | 411131.3 | 0 | 0 | 95997.79 |
| TOP2A | P11388-2 | 0 | 0 | 0 | 0 | 0 |
| TOP2B | Q02880-2 | 196895.6 | 430512.427 | 241747.61 | 0 | 144365.44 |
| TOR1AIP1 | Q5JTV8-3 | 124115.344 | 65518.543 | 0 | 0 | 0 |
| TOR1AIP2 | Q8NFQ8 | 0 | 0 | 0 | 0 | 0 |
| TOR1B | O14657 | 0 | 0 | 0 | 0 | 0 |

| Gene | ID | s3_32 | s3_33 | s4_41 | s4_42 | s4_43 |
|---|---|---|---|---|---|---|
| TOX4 | O94842-2 | 0 | 0 | 0 | 0 | 0 |
| TP53BP1 | Q12888-2 | 131797.871 | 571641.48 | 74586.41 | 229994.494 | 88475.875 |
| TP53BP2 | Q13625-2 | 0 | 0 | 0 | 0 | 0 |
| TP53I3 | Q53FA7 | 0 | 0 | 0 | 0 | 0 |
| TP53RK | Q96S44 | 0 | 0 | 0 | 0 | 0 |
| TPBG | Q13641 | 0 | 0 | 0 | 0 | 0 |
| TPD52 | P55327-2 | 0 | 0 | 0 | 0 | 0 |
| TPD52L1 | Q16890-5 | 0 | 0 | 0 | 0 | 0 |
| TPD52L1 | Q16890-2 | 0 | 0 | 0 | 0 | 0 |
| TPD52L2 | O43399-2 | 274955.06 | 895771.06 | 275247.94 | 608716.56 | 157323.19 |
| TPI1 | P60174-1 | 6844064 | 17421961.24 | 14938750.2 | 21495009.59 | 8635535.484 |
| TPM1 | P09493 | 3366561.7 | 11519742.9 | 9232504.58 | 20310048.78 | 6537402.28 |
| TPM1 | P09493-10 | 830837.7 | 3378080.5 | 2344408.2 | 5866052 | 1487329.5 |
| TPM1 | P09493-5 | 974477.44 | 5604279.5 | 4012633.28 | 5167469.12 | 2285648.88 |
| TPM1 | P09493-6 | 3809237 | 14479404 | 11842369 | 21524342 | 8275104.5 |
| TPM1 | P09493-9 | 857767.8 | 4139272 | 2635535.14 | 5208508.37 | 1872184.25 |
| TPM1 | P09493-4 | 0 | 0 | 41001.223 | 48136.176 | 0 |
| TPM2 | P07951 | 2751724.41 | 5985514.14 | 8512350.836 | 8389777.755 | 4865934.266 |
| TPM2 | P07951-2 | 2538319 | 7976429.78 | 7893942.64 | 6436149.19 | 4769924.47 |
| TPM3 | P06753 | 3282413.33 | 7287264.715 | 6319583.223 | 11557519.68 | 4683158.61 |
| TPM3 | P06753-5 | 1195765.5 | 3464073.223 | 2350705.464 | 3165239.2 | 1649752.5 |
| TPM3 | P06753-6 | 3202808.8 | 5798321.5 | 6187617.89 | 11453464.36 | 5456483 |
| TPM4 | P67936 | 2415426.2 | 6605490.11 | 8929882.055 | 7831620.715 | 5171879.46 |
| TPMT | P51580 | 0 | 0 | 0 | 0 | 0 |
| TPP1 | O14773-2 | 0 | 0 | 0 | 0 | 0 |
| TPP2 | P29144 | 304026.94 | 410583.65 | 482139.192 | 177840.83 | 234392.9 |
| TPPP | O94811 | 0 | 0 | 0 | 211163.84 | 91612.88 |
| TPPP3 | Q9BW30 | 336162.84 | 679437.7 | 1021890.06 | 2666749.5 | 642565.25 |
| TPR | P12270 | 251723.61 | 483486.17 | 135189.95 | 112866.336 | 233767.14 |
| TPRG1L | Q5T0D9-2 | 0 | 0 | 0 | 0 | 0 |
| TPRKB | Q9Y3C4-3 | 0 | 0 | 0 | 0 | 0 |
| TPSB2 | P20231 | 0 | 0 | 0 | 0 | 0 |
| TPT1 | P13693 | 603611 | 952348.44 | 488697.06 | 445984.84 | 574791.6 |
| TRA2A | Q13595-3 | 179893.02 | 144064.6 | 0 | 0 | 190476.03 |
| TRA2A | Q13595-2 | 0 | 0 | 0 | 0 | 0 |
| TRA2B | P62995 | 1133142 | 1617764.1 | 950991.06 | 1348185 | 813665.2 |
| TRA2B | P62995-3 | 127240.181 | 279866.65 | 170340.77 | 114484.9 | 119044.2 |
| TRAF6 | Q9Y4K3 | 0 | 0 | 0 | 0 | 0 |
| TRAFD1 | O14545 | 0 | 0 | 0 | 0 | 0 |
| TRAM1 | Q15629-2 | 0 | 0 | 0 | 43499.555 | 0 |
| TRAM2 | Q15035 | 0 | 32798.742 | 0 | 0 | 0 |
| TRAP1 | Q12931-2 | 323799.6 | 4443514.45 | 319702.3 | 0 | 214280.92 |
| TRAPPC11 | Q7Z392-3 | 0 | 0 | 0 | 0 | 0 |

| Gene | ID | s3_32 | s3_33 | s4_41 | s4_42 | s4_43 |
|---|---|---|---|---|---|---|
| TRAPPC12 | Q8WVT3 | 0 | 0 | 0 | 0 | 0 |
| TRAPPC2 | P0DI81 | 0 | 0 | 0 | 0 | 0 |
| TRAPPC2L | Q9UL33-2 | 0 | 0 | 0 | 0 | 0 |
| TRAPPC3 | O43617 | 0 | 0 | 0 | 0 | 0 |
| TRAPPC4 | Q9Y296 | 0 | 0 | 0 | 0 | 0 |
| TRAPPC6B | Q86SZ2 | 0 | 0 | 0 | 0 | 0 |
| TRAPPC9 | Q96Q05-2 | 0 | 0 | 0 | 0 | 0 |
| TRDN | Q13061 | 0 | 0 | 147581.851 | 138147.06 | 99196.46 |
| TRERF1 | Q96PN7-4 | 0 | 0 | 0 | 0 | 0 |
| TREX2 | Q9BQ50-1 | 0 | 0 | 0 | 0 | 0 |
| TRIM16 | O95361 | 69050.09 | 0 | 100548.24 | 0 | 65611.984 |
| TRIM2 | Q9C040-2 | 66618.266 | 257265.6 | 0 | 0 | 0 |
| TRIM21 | P19474 | 0 | 0 | 0 | 0 | 0 |
| TRIM24 | O15164 | 0 | 0 | 0 | 0 | 0 |
| TRIM24 | O15164-2 | 0 | 0 | 0 | 0 | 0 |
| TRIM25 | Q14258 | 0 | 0 | 0 | 0 | 155941.42 |
| TRIM26 | Q12899 | 0 | 0 | 0 | 0 | 0 |
| TRIM28 | Q13263 | 839557.456 | 2505915.77 | 705598.18 | 695021.27 | 615935.204 |
| TRIM29 | Q14134-2 | 0 | 0 | 0 | 0 | 0 |
| TRIM32 | Q13049 | 0 | 0 | 0 | 0 | 0 |
| TRIM33 | Q9UPN9-2 | 0 | 0 | 0 | 0 | 0 |
| TRIM33 | Q9UPN9 | 0 | 0 | 0 | 0 | 0 |
| TRIM54 | Q9BYV2 | 0 | 0 | 583104.5 | 806931.2 | 293287.12 |
| TRIM54 | Q9BYV2-2 | 0 | 0 | 62200.086 | 61952.656 | 0 |
| TRIM55 | Q9BYV6-2 | 529946.107 | 0 | 982917.61 | 974786.996 | 610040.42 |
| TRIM58 | Q8NG06 | 0 | 0 | 0 | 0 | 0 |
| TRIM59 | Q8IWR1 | 31595.51 | 27389.748 | 184697.7 | 0 | 0 |
| TRIM63 | Q969Q1 | 355222.6 | 0 | 684599.716 | 52728.19 | 556407.507 |
| TRIM65 | Q6PJ69 | 0 | 0 | 0 | 0 | 0 |
| TRIM72 | Q6ZMU5 | 1248596.241 | 543139.403 | 2772692.076 | 3446201.163 | 1045724.3 |
| TRIO | O75962 | 100003.586 | 0 | 0 | 0 | 100004.055 |
| TRIO | O75962-2 | 0 | 0 | 49475.125 | 48983.496 | 56264.69 |
| TRIOBP | Q9H2D6-2 | 0 | 0 | 0 | 0 | 0 |
| TRIOBP | Q9H2D6-3 | 0 | 38107.582 | 0 | 0 | 0 |
| TRIP10 | Q15642 | 93503.94 | 0 | 116430.92 | 176755.06 | 0 |
| TRIP11 | Q15643-2 | 0 | 46391.51 | 64975.324 | 0 | 56102.03 |
| TRIP12 | Q14669-2 | 47110.402 | 0 | 0 | 0 | 0 |
| TRIP13 | Q15645 | 0 | 0 | 0 | 0 | 0 |
| TRIP4 | Q15650 | 0 | 0 | 0 | 0 | 0 |
| TRIP6 | Q15654 | 0 | 43007.637 | 0 | 0 | 36853.41 |
| TRIQK | Q629K1 | 0 | 0 | 0 | 0 | 0 |
| TRMT1 | Q9NXH9-2 | 0 | 0 | 0 | 0 | 0 |
| TRMT10C | Q7L0Y3 | 0 | 0 | 251916.69 | 0 | 311618.1 |

| Gene | ID | s3_32 | s3_33 | s4_41 | s4_42 | s4_43 |
|---|---|---|---|---|---|---|
| TRMT11 | Q7Z4G4-2 | 0 | 0 | 0 | 0 | 0 |
| TRMT112 | Q9UI30 | 0 | 0 | 0 | 0 | 0 |
| TRMT1L | Q7Z2T5 | 0 | 0 | 0 | 0 | 0 |
| TRMT5 | Q32P41 | 0 | 0 | 0 | 0 | 0 |
| TRMT6 | Q9UJA5 | 0 | 0 | 0 | 0 | 0 |
| TRMT61A | Q96FX7 | 0 | 0 | 0 | 0 | 0 |
| TRMT9B | Q9P272 | 0 | 0 | 14965548 | 0 | 0 |
| TRNT1 | Q96Q11-2 | 0 | 0 | 0 | 0 | 0 |
| TRO | Q12816-2 | 0 | 0 | 0 | 0 | 0 |
| TRPC7 | Q9HCX4-2 | 0 | 0 | 0 | 0 | 0 |
| TRPS1 | Q9UHF7-2 | 0 | 0 | 0 | 0 | 0 |
| TRPT1 | Q86TN4-2 | 0 | 0 | 0 | 0 | 0 |
| TRPV4 | Q9HBA0-2 | 0 | 0 | 0 | 0 | 0 |
| TRRAP | Q9Y4A5-2 | 29035.701 | 26791.064 | 30756.139 | 0 | 0 |
| TSC1 | Q92574-2 | 0 | 0 | 0 | 0 | 0 |
| TSC2 | P49815-2 | 0 | 0 | 0 | 0 | 0 |
| TSC22D1 | Q15714 | 0 | 0 | 0 | 0 | 0 |
| TSC22D1 | Q15714-2 | 0 | 0 | 0 | 0 | 0 |
| TSC22D1 | Q15714-3 | 0 | 0 | 0 | 0 | 0 |
| TSC22D2 | O75157-2 | 0 | 0 | 0 | 0 | 64495.652 |
| TSC22D3 | Q99576-3 | 0 | 0 | 0 | 0 | 0 |
| TSC22D4 | Q9Y3Q8 | 0 | 0 | 0 | 0 | 0 |
| TSFM | P43897 | 0 | 0 | 0 | 0 | 0 |
| TSG101 | Q99816 | 44396.91 | 61528.55 | 0 | 0 | 0 |
| TSN | Q15631 | 164487.14 | 0 | 171629.31 | 0 | 131113.44 |
| TSNAX | Q99598 | 277738.1 | 225591.2 | 451840.97 | 0 | 409880.78 |
| TSPAN14 | Q8NG11-2 | 0 | 0 | 0 | 0 | 0 |
| TSPAN18 | Q96SJ8 | 0 | 0 | 0 | 0 | 0 |
| TSPAN33 | Q86UF1 | 0 | 0 | 0 | 0 | 0 |
| TSPAN4 | O14817 | 0 | 0 | 0 | 0 | 0 |
| TSPAN6 | O43657 | 0 | 0 | 0 | 0 | 0 |
| TSPO | P30536 | 24859.885 | 0 | 0 | 0 | 0 |
| TSPYL5 | Q86VY4 | 108805.35 | 0 | 122159.47 | 0 | 0 |
| TSR1 | Q2NL82 | 0 | 0 | 0 | 0 | 0 |
| TST | Q16762 | 77620.39 | 0 | 84743.56 | 0 | 0 |
| TSTA3 | Q13630 | 0 | 0 | 0 | 0 | 128710.65 |
| TSTD1 | Q8NFU3-3 | 0 | 0 | 0 | 0 | 0 |
| TTC1 | Q99614 | 94528.58 | 0 | 146340.48 | 0 | 133632.08 |
| TTC14 | Q96N46 | 0 | 0 | 0 | 0 | 0 |
| TTC17 | Q96AE7-2 | 0 | 0 | 0 | 0 | 0 |
| TTC30B | Q8N4P2 | 0 | 0 | 0 | 0 | 0 |
| TTC37 | Q6PGP7 | 91941.43 | 28861.82 | 120123.41 | 0 | 0 |
| TTC38 | Q5R3I4 | 0 | 0 | 0 | 0 | 0 |

| Gene | ID | s3_32 | s3_33 | s4_41 | s4_42 | s4_43 |
| --- | --- | --- | --- | --- | --- | --- |
| TTC5 | Q8N0Z6 | 0 | 0 | 0 | 0 | 0 |
| TTC9C | Q8N5M4 | 0 | 0 | 0 | 0 | 0 |
| TTLL12 | Q14166 | 173704.05 | 279291.25 | 0 | 0 | 159992.42 |
| TTN | Q8WZ42-12 | 2257789.38 | 1644354.17 | 3979968.1 | 3563153.3 | 2833245.35 |
| TTN | Q8WZ42-13 | 2238468.25 | 1626939.84 | 3938571.6 | 3541781.6 | 2815085.45 |
| TTN | Q8WZ42-6 | 1538818.86 | 693943.33 | 2578167.7 | 2294174.14 | 1780589.12 |
| TTN | Q8WZ42-10 | 662001.94 | 413841.72 | 1107375.6 | 1374803.5 | 1128172 |
| TTN | Q8WZ42-8 | 1572150.75 | 1004274.62 | 2481329.2 | 2887250 | 2172057.5 |
| TTR | P02766 | 1407906 | 434669.1 | 2126421.628 | 1314120.417 | 1778722.33 |
| TTYH3 | Q9C0H2-2 | 0 | 0 | 0 | 0 | 0 |
| TUBA1A | Q71U36 | 18180160.36 | 20619637.73 | 13716075 | 8786808.02 | 11649006.86 |
| TUBA1B | P68363 | 15515632.5 | 17729724.66 | 11017515.3 | 7525060.1 | 9535546.77 |
| TUBA1C | Q9BQE3 | 13712625.73 | 16857489.39 | 10013676.84 | 7287375.68 | 9860586.07 |
| TUBA3C | P0DPH7 | 8349836 | 11003597 | 6456765.5 | 3597644 | 4975618 |
| TUBA3E | Q6PEY2 | 1969016.8 | 2886256.2 | 1312783.2 | 1783262.5 | 1966063.6 |
| TUBA4A | P68366 | 6806077.1 | 10142698 | 5140583.9 | 4144424.7 | 4665715.1 |
| TUBA4A | P68366-2 | 164448.97 | 188925.12 | 143072.02 | 155621.17 | 101176.58 |
| TUBA8 | Q9NY65 | 6531755.67 | 8619388.72 | 4290033.68 | 3316219.17 | 4349353.93 |
| TUBB | P07437 | 9539572.17 | 12560483.42 | 6706887.16 | 4742900.9 | 7092439.2 |
| TUBB1 | Q9H4B7 | 265640.72 | 726627.92 | 81512 | 74622.92 | 152491.645 |
| TUBB2A | Q13885 | 8814939.22 | 12253985.78 | 7893261.29 | 4593575.45 | 7533587.8 |
| TUBB2B | Q9BVA1 | 8581652.62 | 11823133.68 | 7545842.89 | 4607280.45 | 7463925.4 |
| TUBB3 | Q13509 | 8242320.72 | 7800266.13 | 8373818.02 | 4112101.96 | 5361196.8 |
| TUBB4A | P04350 | 4819315.4 | 7537722.88 | 3060552.07 | 2692509.86 | 3386893.47 |
| TUBB4B | P68371 | 7120522.62 | 8395076.47 | 5182493.78 | 3648752.34 | 5421900.74 |
| TUBB6 | Q9BUF5 | 1380075.167 | 3278267.11 | 1132557.02 | 1300343.67 | 780505.46 |
| TUBB8 | Q3ZCM7 | 2481863.42 | 5338978 | 1428656.05 | 1262823.18 | 1120855.14 |
| TUBB8B | A6NNZ2 | 1521552.1 | 5979692 | 1068565.1 | 621039.1 | 702536.6 |
| TUBG1 | P23258 | 120810.48 | 45723.367 | 36691.965 | 0 | 137976.322 |
| TUBGCP2 | Q9BSJ2-4 | 0 | 21480.28 | 39401.95 | 44756.254 | 47557.98 |
| TUBGCP3 | Q96CW5-2 | 47576.816 | 45046.2 | 38509.72 | 55748.848 | 0 |
| TUBGCP5 | Q96RT8-2 | 0 | 0 | 0 | 0 | 0 |
| TUBGCP6 | Q96RT7-2 | 0 | 0 | 0 | 0 | 0 |
| TUFM | P49411 | 528879.37 | 1250767.39 | 507683.954 | 547933.033 | 389019.96 |
| TUSC3 | Q13454-2 | 0 | 0 | 0 | 0 | 0 |
| TUT1 | Q9H6E5 | 0 | 0 | 0 | 0 | 0 |
| TUT4 | Q5TAX3 | 0 | 0 | 0 | 0 | 0 |
| TWF1 | Q12792 | 87648.63 | 0 | 0 | 0 | 77711.24 |
| TWF1 | Q12792-4 | 0 | 0 | 0 | 0 | 0 |
| TWF2 | Q6IBS0 | 200970.73 | 439777.2 | 265488.62 | 290803.38 | 179744.03 |
| TWIST1 | Q15672 | 0 | 0 | 0 | 0 | 0 |
| TXLNA | P40222 | 0 | 0 | 0 | 0 | 0 |
| TXLNB | Q8N3L3 | 354878.9 | 0 | 624149.28 | 662590.04 | 431651.64 |

| Gene | ID | s3_32 | s3_33 | s4_41 | s4_42 | s4_43 |
| --- | --- | --- | --- | --- | --- | --- |
| TXN | P10599 | 641464.7 | 684732.6 | 637684.9 | 971964.5 | 336677.28 |
| TXN2 | Q99757 | 315642.6 | 186608.12 | 373147.2 | 352190.75 | 229946.23 |
| TXNDC12 | O95881 | 189662.56 | 337726.2 | 786207.94 | 0 | 374404.12 |
| TXNDC15 | Q96J42-2 | 0 | 0 | 0 | 0 | 0 |
| TXNDC17 | Q9BRA2 | 203135.94 | 443302.88 | 393461.53 | 0 | 247560.28 |
| TXNDC5 | Q8NBS9 | 1077460.5 | 1362587 | 835102.7 | 899021.5 | 778084.06 |
| TXNDC5 | Q8NBS9-2 | 49388.523 | 117415.73 | 62770.176 | 0 | 0 |
| TXNL1 | O43396 | 208751.77 | 335911.22 | 660707.06 | 506870.97 | 431355.9 |
| TXNL4A | P83876 | 0 | 0 | 0 | 0 | 0 |
| TXNRD1 | Q16881-2 | 314584.22 | 439187.16 | 502602.12 | 438050.84 | 336602.72 |
| TXNRD1 | Q16881 | 0 | 0 | 0 | 0 | 0 |
| TXNRD2 | Q9NNW7-2 | 0 | 0 | 0 | 0 | 0 |
| TYMP | P19971 | 0 | 0 | 0 | 0 | 0 |
| TYMS | P04818 | 0 | 0 | 0 | 0 | 0 |
| U2AF1L4 | Q8WU68-3 | 0 | 102765.26 | 0 | 0 | 0 |
| U2AF1L5 | P0DN76 | 259772.02 | 837408.12 | 325246.34 | 440028.75 | 252696.1 |
| U2AF2 | P26368-2 | 1024963.94 | 1655228.56 | 774323.2 | 913945.2 | 582405.5 |
| U2SURP | O15042-2 | 0 | 69706.58 | 0 | 0 | 0 |
| UACA | Q9BZF9-2 | 0 | 17844.553 | 0 | 0 | 0 |
| UAP1 | Q16222 | 121359.766 | 0 | 0 | 0 | 0 |
| UBA1 | P22314-2 | 1009961.1 | 1723915.299 | 1070783.1 | 625659.6 | 1087684.9 |
| UBA1 | P22314 | 0 | 62843.918 | 76115.38 | 0 | 73291.69 |
| UBA2 | Q9UBT2 | 174282.98 | 432588.4 | 171499.19 | 0 | 192723.17 |
| UBA3 | Q8TBC4-2 | 196211.4 | 135386.73 | 204454.61 | 168679.7 | 249630.55 |
| UBA5 | Q9GZZ9 | 266613.22 | 0 | 238825.02 | 0 | 272663.34 |
| UBA5 | Q9GZZ9-2 | 0 | 0 | 0 | 0 | 0 |
| UBA6 | A0AVT1 | 300808.28 | 0 | 389999.5 | 0 | 363048.22 |
| UBA6 | A0AVT1-2 | 0 | 0 | 0 | 0 | 0 |
| UBAC1 | Q9BSL1 | 0 | 0 | 0 | 0 | 0 |
| UBAC2 | Q8NBM4 | 0 | 25573.387 | 26836.145 | 0 | 0 |
| UBAP1 | Q9NZ09-2 | 0 | 0 | 0 | 0 | 0 |
| UBAP2 | Q5T6F2 | 0 | 70757.24 | 59662.492 | 80150.57 | 68029.12 |
| UBAP2 | Q5T6F2-2 | 0 | 0 | 0 | 0 | 0 |
| UBAP2L | Q14157-1 | 197090.395 | 75183.62 | 175953.23 | 92760.555 | 192160.15 |
| UBAP2L | Q14157-5 | 68792.48 | 75261.086 | 80033.336 | 92760.6 | 83878.234 |
| UBASH3B | Q8TF42 | 0 | 0 | 0 | 0 | 0 |
| UBE2A | P49459 | 0 | 0 | 0 | 0 | 81529.62 |
| UBE2B | P63146 | 0 | 0 | 117070.51 | 0 | 94007.13 |
| UBE2C | O00762 | 0 | 0 | 0 | 0 | 0 |
| UBE2D1 | P51668 | 0 | 0 | 0 | 0 | 0 |
| UBE2D3 | P61077-2 | 470642.9 | 531224.06 | 573662.3 | 339336.66 | 438075.72 |
| UBE2D4 | Q9Y2X8 | 444702.75 | 0 | 557850.2 | 323066.38 | 456163.03 |
| UBE2E1 | P51965 | 0 | 0 | 0 | 0 | 0 |

| Gene | ID | s3_32 | s3_33 | s4_41 | s4_42 | s4_43 |
|---|---|---|---|---|---|---|
| UBE2E3 | Q969T4 | 0 | 0 | 0 | 0 | 0 |
| UBE2G1 | P62253 | 0 | 0 | 97248.08 | 213583.44 | 94907.28 |
| UBE2G2 | P60604-2 | 0 | 0 | 0 | 0 | 0 |
| UBE2H | P62256-2 | 0 | 0 | 0 | 0 | 0 |
| UBE2I | P63279 | 155801.22 | 314853.97 | 0 | 0 | 173202.45 |
| UBE2K | P61086 | 0 | 0 | 0 | 0 | 87751.79 |
| UBE2L3 | P68036-3 | 385522.12 | 688267.7 | 680108 | 726103.25 | 715547.75 |
| UBE2L5 | A0A1B0GUS4 | 401506.25 | 500242.44 | 612975.44 | 556989.75 | 604209.94 |
| UBE2L6 | O14933-2 | 0 | 0 | 0 | 0 | 0 |
| UBE2M | P61081 | 0 | 0 | 0 | 0 | 106205.05 |
| UBE2N | P61088 | 625822.44 | 2174085 | 958815.4 | 1402935 | 447485.9 |
| UBE2O | Q9C0C9 | 70256.97 | 0 | 0 | 0 | 43809.54 |
| UBE2Q1 | Q7Z7E8 | 0 | 0 | 0 | 0 | 0 |
| UBE2R2 | Q712K3 | 0 | 0 | 0 | 0 | 0 |
| UBE2S | Q16763 | 0 | 0 | 0 | 0 | 0 |
| UBE2V1 | Q13404-1 | 0 | 0 | 0 | 0 | 253715.45 |
| UBE2V2 | Q15819 | 0 | 0 | 0 | 0 | 248732.52 |
| UBE2Z | Q9H832-2 | 0 | 0 | 0 | 0 | 0 |
| UBE3A | Q05086-3 | 75956.945 | 0 | 80225.33 | 0 | 79518.12 |
| UBE3A | Q05086 | 0 | 0 | 0 | 0 | 0 |
| UBE3A | Q05086-2 | 0 | 0 | 0 | 0 | 0 |
| UBE3C | Q15386 | 0 | 0 | 0 | 0 | 0 |
| UBE4A | Q14139-2 | 0 | 0 | 0 | 0 | 0 |
| UBE4B | O95155-2 | 0 | 0 | 0 | 0 | 0 |
| UBFD1 | O14562 | 325804.7 | 0 | 341772.94 | 537462.2 | 239475.47 |
| UBL4A | P11441 | 0 | 0 | 0 | 0 | 0 |
| UBL5 | Q9BZL1 | 0 | 0 | 0 | 0 | 0 |
| UBL7 | Q96S82 | 0 | 0 | 84974.16 | 0 | 0 |
| UBLCP1 | Q8WVY7 | 0 | 0 | 0 | 0 | 166311.6 |
| UBP1 | Q9NZI7-4 | 0 | 0 | 0 | 0 | 0 |
| UBQLN1 | Q9UMX0 | 724970.733 | 536643.56 | 635510.145 | 378053.06 | 526155.01 |
| UBQLN2 | Q9UHD9 | 562698.723 | 553853.56 | 524071.12 | 522743.34 | 602190.83 |
| UBQLN4 | Q9NRR5 | 640632.346 | 450440.15 | 94194.445 | 371980.745 | 558757.07 |
| UBR1 | Q8IWV7 | 0 | 0 | 0 | 0 | 0 |
| UBR3 | Q6ZT12-4 | 0 | 0 | 32081.87 | 0 | 0 |
| UBR4 | Q5T4S7-2 | 120903.401 | 28488.46 | 130863.899 | 30602.26 | 124936.668 |
| UBR5 | O95071-2 | 0 | 0 | 0 | 0 | 0 |
| UBR7 | Q8N806 | 0 | 0 | 0 | 0 | 0 |
| UBTD2 | Q8WUN7 | 0 | 0 | 0 | 0 | 0 |
| UBTF | P17480-2 | 0 | 525991.7 | 0 | 0 | 0 |
| UBXN1 | Q04323 | 165036.98 | 0 | 0 | 298529.75 | 211980.31 |
| UBXN1 | Q04323-2 | 0 | 0 | 0 | 0 | 0 |
| UBXN4 | Q92575 | 0 | 48592.75 | 0 | 0 | 0 |

| Gene | ID | s3_32 | s3_33 | s4_41 | s4_42 | s4_43 |
|---|---|---|---|---|---|---|
| UBXN6 | Q9BZV1-2 | 167147.7 | 0 | 322769.6 | 298457.78 | 272353.6 |
| UBXN7 | O94888 | 0 | 0 | 0 | 0 | 0 |
| UCHL1 | P09936 | 258406.39 | 460626.53 | 0 | 0 | 0 |
| UCHL3 | P15374 | 0 | 0 | 0 | 0 | 0 |
| UCHL5 | Q9Y5K5-2 | 0 | 0 | 0 | 0 | 0 |
| UFC1 | Q9Y3C8 | 0 | 0 | 0 | 0 | 0 |
| UFD1 | Q92890-1 | 117260.07 | 0 | 0 | 0 | 123010.79 |
| UFL1 | O94874 | 98824.086 | 0 | 105192.24 | 0 | 104100.77 |
| UFL1 | O94874-2 | 0 | 42247.43 | 47777.855 | 48607.7 | 48861.332 |
| UFM1 | P61960 | 580347.3 | 584640 | 598441.06 | 853872 | 655292.7 |
| UFM1 | P61960-2 | 0 | 0 | 0 | 0 | 0 |
| UFSP2 | Q9NUQ7 | 0 | 0 | 0 | 0 | 0 |
| UGDH | O60701 | 402769.22 | 1360189.192 | 486957.22 | 434809.84 | 408940.94 |
| UGGT1 | Q9NYU2-2 | 195156.64 | 238538.27 | 170564.05 | 85344.37 | 160424.9 |
| UGP2 | Q16851 | 877667.5 | 941148.29 | 1862015.242 | 1919570.92 | 1387553.21 |
| UGP2 | Q16851-2 | 0 | 0 | 0 | 0 | 0 |
| UGT2B15 | P54855 | 0 | 0 | 0 | 0 | 0 |
| UHRF1 | Q96T88-2 | 0 | 0 | 0 | 0 | 0 |
| UHRF2 | Q96PU4 | 0 | 0 | 0 | 0 | 0 |
| ULBP3 | Q9BZM4 | 0 | 0 | 0 | 0 | 0 |
| UMOD | P07911-2 | 0 | 0 | 0 | 0 | 0 |
| UMPS | P11172 | 74920.86 | 0 | 0 | 0 | 85004.38 |
| UMPS | P11172-2 | 0 | 0 | 0 | 0 | 0 |
| UNC119 | Q13432-2 | 0 | 0 | 0 | 0 | 0 |
| UNC119B | A6NIH7 | 0 | 0 | 0 | 0 | 0 |
| UNC45A | Q9H3U1-2 | 0 | 0 | 0 | 0 | 0 |
| UNC45B | Q8IWX7 | 709926.25 | 0 | 1209217 | 423441.9 | 954113.4 |
| UNC45B | Q8IWX7-3 | 0 | 0 | 65830.414 | 82385.21 | 58770.22 |
| UNC45B | Q8IWX7-2 | 24845.244 | 0 | 0 | 0 | 0 |
| UNK | Q9C0B0 | 0 | 0 | 0 | 0 | 0 |
| UPF1 | Q92900-2 | 173075.07 | 468761.11 | 170148.83 | 72011.75 | 168380.05 |
| UPF2 | Q9HAU5 | 0 | 0 | 0 | 0 | 0 |
| UPK1B | O75841 | 0 | 0 | 0 | 0 | 0 |
| UQCC2 | Q9BRT2 | 0 | 0 | 0 | 0 | 0 |
| UQCC3 | Q6UW78 | 0 | 0 | 0 | 0 | 0 |
| UQCR10 | Q9UDW1 | 0 | 0 | 0 | 30969.541 | 0 |
| UQCR11 | O14957 | 0 | 0 | 0 | 0 | 0 |
| UQCRB | P14927 | 133357.83 | 118647.12 | 93462.04 | 89361.36 | 82060.3 |
| UQCRC1 | P31930 | 711978.674 | 904061.368 | 678594.055 | 580110.86 | 619521.58 |
| UQCRC2 | P22695 | 525403.71 | 945188.69 | 398203.14 | 392264.483 | 257560.025 |
| UQCRFS1 | P47985 | 630125.616 | 548079.24 | 775876.195 | 583798.476 | 469600.58 |
| UQCRFS1P1 | P0C7P4 | 578440.5 | 493028 | 763741.17 | 529604.13 | 577633.59 |
| UQCRH | P07919 | 93288.234 | 76546.97 | 59048.68 | 62045.07 | 58979.22 |

| Gene | ID | s3_32 | s3_33 | s4_41 | s4_42 | s4_43 |
|---|---|---|---|---|---|---|
| UQCRQ | O14949 | 0 | 0 | 0 | 0 | 0 |
| URI1 | O94763-2 | 0 | 0 | 0 | 0 | 0 |
| URM1 | Q9BTM9-2 | 0 | 0 | 0 | 0 | 0 |
| UROD | P06132 | 243218.94 | 129313.74 | 187347.17 | 0 | 173003.83 |
| UROS | P10746 | 0 | 0 | 0 | 0 | 0 |
| USE1 | Q9NZ43-2 | 0 | 0 | 0 | 0 | 0 |
| USF1 | P22415 | 0 | 0 | 0 | 0 | 0 |
| USF1 | P22415-2 | 0 | 0 | 0 | 0 | 0 |
| USO1 | O60763 | 160734.402 | 241126.92 | 202972.08 | 260252.605 | 190770.06 |
| USO1 | O60763-2 | 134111.62 | 214285.83 | 198067.56 | 207513.75 | 186258.62 |
| USP10 | Q14694-2 | 136353.67 | 49948.824 | 0 | 0 | 0 |
| USP11 | P51784 | 0 | 0 | 0 | 0 | 0 |
| USP13 | Q92995-2 | 93431.53 | 0 | 99480.664 | 87696.55 | 135926.67 |
| USP13 | Q92995 | 0 | 0 | 0 | 0 | 0 |
| USP14 | P54578 | 138735.4 | 576231.5 | 209630.19 | 342311.4 | 167847.97 |
| USP15 | Q9Y4E8-2 | 0 | 0 | 0 | 0 | 112927.766 |
| USP19 | O94966-2 | 0 | 0 | 0 | 0 | 0 |
| USP2 | O75604 | 0 | 0 | 0 | 0 | 0 |
| USP22 | Q9UPT9-2 | 0 | 0 | 0 | 0 | 0 |
| USP24 | Q9UPU5 | 0 | 27820.328 | 0 | 0 | 0 |
| USP28 | Q96RU2-2 | 0 | 0 | 70208.31 | 0 | 66934.14 |
| USP3 | Q9Y6I4-2 | 0 | 0 | 0 | 0 | 0 |
| USP39 | Q53GS9-2 | 122463.39 | 191580.48 | 0 | 0 | 0 |
| USP4 | Q13107-2 | 0 | 0 | 0 | 0 | 0 |
| USP40 | Q9NVE5-3 | 0 | 0 | 0 | 0 | 0 |
| USP46 | P62068-3 | 0 | 0 | 0 | 0 | 0 |
| USP47 | Q96K76 | 150729.38 | 0 | 0 | 0 | 198750.9 |
| USP47 | Q96K76-2 | 0 | 0 | 0 | 0 | 0 |
| USP48 | Q86UV5 | 0 | 0 | 0 | 0 | 0 |
| USP5 | P45974-2 | 298497.78 | 605017.752 | 582540.12 | 443419.127 | 366152.45 |
| USP7 | Q93009-3 | 141062.73 | 0 | 194307.19 | 0 | 135135.97 |
| USP9X | Q93008-1 | 100979.66 | 27088.957 | 33232.668 | 34552.69 | 73425.195 |
| USP9Y | O00507 | 0 | 0 | 0 | 0 | 0 |
| UTP11 | Q9Y3A2 | 0 | 0 | 0 | 0 | 0 |
| UTP14A | Q9BVJ6-3 | 0 | 0 | 0 | 0 | 0 |
| UTP14C | Q5TAP6 | 0 | 0 | 0 | 0 | 0 |
| UTP15 | Q8TED0-3 | 0 | 0 | 0 | 0 | 0 |
| UTP20 | O75691 | 0 | 0 | 0 | 0 | 0 |
| UTP23 | Q9BRU9-2 | 0 | 0 | 0 | 0 | 0 |
| UTP3 | Q9NQZ2 | 0 | 0 | 0 | 0 | 0 |
| UTP4 | Q969X6 | 0 | 0 | 0 | 0 | 0 |
| UTP6 | Q9NYH9 | 0 | 0 | 0 | 0 | 0 |
| UTRN | P46939-2 | 178030.22 | 81170.539 | 198472.85 | 62370.434 | 156946.744 |

| Gene | ID | s3_32 | s3_33 | s4_41 | s4_42 | s4_43 |
| --- | --- | --- | --- | --- | --- | --- |
| VAC14 | Q08AM6 | 38566.367 | 37119.78 | 0 | 32240.838 | 0 |
| VAMP2 | P63027 | 0 | 0 | 0 | 0 | 0 |
| VAMP3 | Q15836 | 0 | 0 | 0 | 0 | 0 |
| VAMP5 | O95183 | 0 | 0 | 0 | 0 | 0 |
| VAMP7 | P51809 | 0 | 0 | 0 | 0 | 0 |
| VAMP7 | P51809-3 | 0 | 0 | 0 | 0 | 0 |
| VANGL1 | Q8TAA9-2 | 0 | 0 | 0 | 0 | 0 |
| VAPA | Q9P0L0 | 196648.62 | 39724.293 | 466237.12 | 200635.02 | 315550.88 |
| VAPA | Q9P0L0-2 | 49883.17 | 55571.37 | 135536.944 | 137427.934 | 124833.148 |
| VAPB | O95292 | 22812.775 | 0 | 0 | 56027.816 | 0 |
| VARS1 | P26640 | 184427.08 | 444544.175 | 166870.6 | 0 | 163427.4 |
| VASN | Q6EMK4 | 0 | 0 | 0 | 0 | 0 |
| VASP | P50552 | 0 | 0 | 0 | 0 | 0 |
| VAT1 | Q99536 | 637756.3 | 400550.62 | 513538.12 | 0 | 500620.75 |
| VAT1L | Q9HCJ6 | 0 | 0 | 0 | 0 | 0 |
| VAV2 | P52735-2 | 0 | 0 | 0 | 0 | 0 |
| VBP1 | P61758 | 529084.6 | 0 | 779324.56 | 1118295.5 | 532639.25 |
| VCAN | P13611 | 1101306.53 | 2995967.76 | 659827.363 | 1052045.32 | 819858.14 |
| VCL | P18206-2 | 474432.26 | 666014.04 | 779178.11 | 738318.95 | 448451.83 |
| VCP | P55072 | 1673067.678 | 2507837.15 | 1857087.487 | 2030297.89 | 1594168.47 |
| VDAC1 | P21796 | 1503986.5 | 1973690.04 | 1476849.62 | 1245627.31 | 1365579.64 |
| VDAC2 | P45880-1 | 0 | 391965.7 | 0 | 0 | 66718.42 |
| VDAC2 | P45880 | 563921.29 | 604087.605 | 567832.93 | 561348.8 | 551461.34 |
| VDAC3 | Q9Y277 | 771314.116 | 1120535.447 | 710381.29 | 641740.41 | 690075.22 |
| VDAC3 | Q9Y277-2 | 736286.966 | 1011988.597 | 692371.99 | 592830.91 | 643571.06 |
| VEZF1 | Q14119 | 0 | 0 | 0 | 0 | 0 |
| VEZT | Q9HBM0-2 | 0 | 0 | 0 | 0 | 0 |
| VIM | P08670 | 7591258.03 | 7711039.35 | 3630517.58 | 2389049.63 | 3226999.29 |
| VIRMA | Q69YN4-3 | 0 | 0 | 0 | 0 | 0 |
| VKORC1 | Q9BQB6-2 | 0 | 0 | 0 | 0 | 0 |
| VKORC1L1 | Q8N0U8 | 0 | 0 | 0 | 0 | 0 |
| VLDLR | P98155-2 | 0 | 0 | 0 | 0 | 0 |
| VLDLR | P98155 | 0 | 0 | 0 | 0 | 0 |
| VMA21 | Q3ZAQ7 | 0 | 0 | 0 | 0 | 0 |
| VMP1 | Q96GC9-2 | 0 | 0 | 0 | 0 | 0 |
| VPS13A | Q96RL7-2 | 0 | 0 | 0 | 0 | 0 |
| VPS13C | Q709C8-2 | 72478.87 | 0 | 0 | 0 | 66146.49 |
| VPS13D | Q5THJ4-2 | 0 | 0 | 0 | 0 | 0 |
| VPS16 | Q9H269-2 | 0 | 0 | 0 | 0 | 0 |
| VPS25 | Q9BRG1 | 45060.395 | 0 | 138330.14 | 0 | 140647.7 |
| VPS26A | O75436 | 228878.3 | 0 | 225908.88 | 0 | 188808.03 |
| VPS26B | Q4G0F5 | 0 | 0 | 0 | 0 | 0 |
| VPS26C | O14972-2 | 0 | 0 | 0 | 0 | 0 |

| Gene | ID | s3_32 | s3_33 | s4_41 | s4_42 | s4_43 |
|---|---|---|---|---|---|---|
| VPS28 | Q9UK41 | 99470.336 | 47172.9 | 157678.39 | 59967.855 | 136559.44 |
| VPS29 | Q9UBQ0 | 76585.2 | 0 | 78687.97 | 147846.28 | 81603.84 |
| VPS33A | Q96AX1 | 0 | 0 | 0 | 0 | 0 |
| VPS33B | Q9H267-2 | 0 | 0 | 0 | 0 | 0 |
| VPS35 | Q96QK1 | 475285.733 | 401784.617 | 566586.553 | 364705 | 416521.6 |
| VPS35L | Q7Z3J2 | 54239.844 | 0 | 0 | 0 | 66329.91 |
| VPS37A | Q8NEZ2-2 | 0 | 0 | 0 | 0 | 0 |
| VPS37B | Q9H9H4 | 0 | 44363.668 | 0 | 0 | 0 |
| VPS37C | A5D8V6 | 0 | 0 | 0 | 0 | 0 |
| VPS39 | Q96JC1-2 | 0 | 0 | 0 | 0 | 0 |
| VPS41 | P49754-2 | 0 | 0 | 0 | 0 | 0 |
| VPS45 | Q9NRW7 | 0 | 0 | 0 | 0 | 0 |
| VPS4A | Q9UN37 | 41375.88 | 0 | 72829.805 | 0 | 53793.246 |
| VPS4B | O75351 | 122256.16 | 228456.84 | 108011.58 | 0 | 120422.625 |
| VPS50 | Q96JG6 | 0 | 0 | 0 | 0 | 0 |
| VPS50 | Q96JG6-3 | 0 | 0 | 0 | 0 | 0 |
| VPS51 | Q9UID3 | 0 | 0 | 0 | 0 | 0 |
| VPS52 | Q8N1B4 | 0 | 0 | 0 | 0 | 0 |
| VPS53 | Q5VIR6-4 | 0 | 0 | 0 | 0 | 0 |
| VRK1 | Q99986 | 0 | 0 | 0 | 0 | 0 |
| VSIG4 | Q9Y279-3 | 0 | 0 | 0 | 0 | 0 |
| VSIG8 | P0DPA2 | 0 | 0 | 0 | 0 | 0 |
| VTA1 | Q9NP79 | 211317.17 | 804893.56 | 326469.28 | 402860.28 | 172997.28 |
| VTI1A | Q96AJ9-1 | 0 | 0 | 0 | 0 | 0 |
| VTI1B | Q9UEU0-2 | 0 | 0 | 0 | 0 | 0 |
| VTN | P04004 | 88253.49 | 671954.99 | 0 | 0 | 57738.426 |
| VWA1 | Q6PCB0 | 86319.195 | 89804.914 | 80761.24 | 85116.734 | 82761.445 |
| VWA2 | Q5GFL6-2 | 0 | 0 | 0 | 0 | 0 |
| VWA5A | O00534 | 211853.78 | 0 | 767089.547 | 312057.3 | 591138.25 |
| VWA8 | A3KMH1-3 | 0 | 0 | 0 | 0 | 0 |
| VWF | P04275 | 32724.18 | 28802.857 | 0 | 59541.348 | 72622.88 |
| WAC | Q9BTA9-2 | 0 | 0 | 0 | 0 | 0 |
| WARS1 | P23381 | 179837.44 | 457166.4 | 305617.22 | 334629.28 | 247918.1 |
| WARS1 | P23381-2 | 0 | 0 | 0 | 0 | 0 |
| WARS2 | Q9UGM6 | 0 | 0 | 0 | 0 | 0 |
| WASF2 | Q9Y6W5 | 142424.22 | 0 | 147710.84 | 0 | 133111.52 |
| WASF2 | Q9Y6W5-2 | 0 | 63854.508 | 0 | 0 | 0 |
| WASH3P | C4AMC7 | 0 | 0 | 0 | 0 | 0 |
| WASHC1 | A8K0Z3 | 0 | 0 | 0 | 0 | 0 |
| WASHC2A | Q641Q2-2 | 94466.85 | 0 | 124561.88 | 138919.45 | 129373.98 |
| WASHC2C | Q9Y4E1-1 | 99871.34 | 0 | 130483.22 | 0 | 134244.25 |
| WASHC4 | Q2M389-2 | 0 | 0 | 0 | 0 | 0 |
| WASHC5 | Q12768 | 0 | 0 | 0 | 0 | 58434.906 |

| Gene | ID | s3_32 | s3_33 | s4_41 | s4_42 | s4_43 |
|---|---|---|---|---|---|---|
| WASL | O00401 | 200613.19 | 0 | 0 | 0 | 147029.75 |
| WBP11 | Q9Y2W2 | 0 | 0 | 0 | 0 | 0 |
| WBP2 | Q969T9-2 | 0 | 0 | 0 | 0 | 0 |
| WBP4 | O75554-2 | 0 | 0 | 0 | 0 | 0 |
| WDFY1 | Q8IWB7 | 0 | 0 | 0 | 0 | 0 |
| WDHD1 | O75717-2 | 0 | 0 | 0 | 0 | 0 |
| WDHD1 | O75717 | 0 | 0 | 0 | 0 | 0 |
| WDR1 | O75083 | 399186.22 | 1374488.134 | 598704.8 | 677542.803 | 513882.502 |
| WDR11 | Q9BZH6 | 0 | 0 | 0 | 0 | 0 |
| WDR12 | Q9GZL7 | 0 | 0 | 0 | 0 | 0 |
| WDR13 | Q9H1Z4-2 | 0 | 0 | 0 | 0 | 0 |
| WDR18 | Q9BV38 | 0 | 0 | 0 | 0 | 0 |
| WDR26 | Q9H7D7-2 | 0 | 34072.973 | 0 | 0 | 0 |
| WDR27 | A2RRH5-4 | 0 | 0 | 0 | 0 | 0 |
| WDR3 | Q9UNX4 | 0 | 0 | 0 | 0 | 0 |
| WDR33 | Q9C0J8 | 0 | 0 | 0 | 0 | 0 |
| WDR36 | Q8NI36 | 0 | 0 | 0 | 0 | 0 |
| WDR37 | Q9Y2I8-2 | 0 | 0 | 0 | 0 | 0 |
| WDR4 | P57081-2 | 0 | 0 | 0 | 0 | 0 |
| WDR43 | Q15061 | 0 | 0 | 0 | 0 | 0 |
| WDR44 | Q5JSH3-2 | 134817.31 | 0 | 255575.2 | 182658.52 | 199160.94 |
| WDR45B | Q5MNZ6 | 0 | 0 | 0 | 0 | 0 |
| WDR46 | O15213 | 0 | 0 | 0 | 0 | 0 |
| WDR48 | Q8TAF3-4 | 0 | 0 | 0 | 0 | 0 |
| WDR5 | P61964 | 98146.83 | 57457.07 | 45593.855 | 39738.008 | 85951.3 |
| WDR6 | Q9NNW5 | 0 | 0 | 0 | 0 | 0 |
| WDR61 | Q9GZS3 | 403643.47 | 557117.74 | 350344.48 | 477132.372 | 475252.773 |
| WDR62 | O43379-4 | 0 | 0 | 0 | 0 | 0 |
| WDR70 | Q9NW82 | 0 | 0 | 0 | 0 | 0 |
| WDR76 | Q9H967 | 0 | 0 | 0 | 0 | 0 |
| WDR77 | Q9BQA1 | 97686.6 | 55611.465 | 0 | 0 | 0 |
| WDR82 | Q6UXN9 | 468867.064 | 552578.46 | 555885.97 | 73751.21 | 534321.78 |
| WDR83OS | Q9Y284 | 1565027 | 0 | 2717486.2 | 4037011.2 | 6504439.5 |
| WDR89 | Q96FK6 | 0 | 0 | 0 | 0 | 0 |
| WDR92 | Q96MX6-2 | 0 | 0 | 0 | 0 | 0 |
| WFS1 | O76024 | 30925.264 | 29418.064 | 0 | 0 | 0 |
| WHAMM | Q8TF30 | 0 | 0 | 0 | 0 | 0 |
| WIPF1 | O43516-2 | 0 | 0 | 0 | 0 | 0 |
| WIPI1 | Q5MNZ9-2 | 0 | 0 | 0 | 0 | 0 |
| WIPI2 | Q9Y4P8-4 | 0 | 0 | 0 | 0 | 80511.9 |
| WIPI2 | Q9Y4P8-2 | 0 | 0 | 0 | 0 | 0 |
| WIZ | O95785-3 | 0 | 0 | 0 | 0 | 0 |
| WLS | Q5T9L3-2 | 0 | 25564.027 | 0 | 0 | 0 |

| Gene | ID | s3_32 | s3_33 | s4_41 | s4_42 | s4_43 |
|---|---|---|---|---|---|---|
| WNK1 | Q9H4A3-5 | 0 | 0 | 0 | 0 | 0 |
| WNK1 | Q9H4A3-2 | 0 | 0 | 0 | 0 | 0 |
| WRNIP1 | Q96S55-2 | 0 | 0 | 0 | 0 | 0 |
| WSCD1 | Q658N2 | 0 | 0 | 0 | 0 | 0 |
| WT1 | P19544-2 | 0 | 0 | 0 | 0 | 0 |
| WTAP | Q15007 | 0 | 0 | 0 | 0 | 0 |
| XAB2 | Q9HCS7 | 0 | 0 | 40213.957 | 0 | 0 |
| XIRP1 | Q702N8-2 | 105378.87 | 0 | 229481.89 | 221396.86 | 122617.91 |
| XIRP1 | Q702N8 | 98812.82 | 43596.7 | 77717.766 | 93301.555 | 84957.66 |
| XIRP2 | A4UGR9-2 | 5966656.5 | 0 | 123083.266 | 84414.445 | 104233.86 |
| XP32 | Q5T750 | 0 | 0 | 0 | 0 | 0 |
| XPA | P23025 | 0 | 0 | 0 | 0 | 0 |
| XPNPEP1 | Q9NQW7-3 | 330597.3 | 384397.34 | 401874.8 | 410161.47 | 360417 |
| XPNPEP1 | Q9NQW7-2 | 0 | 0 | 0 | 0 | 0 |
| XPNPEP3 | Q9NQH7-2 | 0 | 0 | 0 | 0 | 0 |
| XPO1 | O14980 | 460610.92 | 469366.51 | 528669.27 | 398477.86 | 387633.11 |
| XPO4 | Q9C0E2 | 0 | 0 | 0 | 0 | 0 |
| XPO5 | Q9HAV4 | 74791.14 | 0 | 0 | 0 | 0 |
| XPO7 | Q9UIA9 | 162749.888 | 29488.975 | 142452.94 | 0 | 113330.91 |
| XPOT | O43592 | 111809.46 | 0 | 0 | 0 | 99799.07 |
| XRCC1 | P18887 | 0 | 0 | 0 | 0 | 0 |
| XRCC4 | Q13426-2 | 0 | 0 | 0 | 0 | 0 |
| XRCC5 | P13010 | 1250371.4 | 798823.5 | 1150878.53 | 690151.4 | 1188092.5 |
| XRCC6 | P12956 | 1089885.1 | 1320888.612 | 1161771.14 | 726220.9 | 860059.2 |
| XRN2 | Q9H0D6-2 | 92448.76 | 0 | 0 | 0 | 66912.49 |
| XRN2 | Q9H0D6 | 0 | 42986.324 | 60901.188 | 0 | 0 |
| XXYLT1 | Q8NBI6 | 0 | 23810.625 | 0 | 0 | 0 |
| XYLB | O75191-2 | 0 | 0 | 0 | 0 | 0 |
| XYLT1 | Q86Y38 | 0 | 0 | 0 | 0 | 0 |
| YAP1 | P46937-2 | 0 | 428905.82 | 0 | 0 | 0 |
| YARS1 | P54577 | 199136.1 | 0 | 173382.73 | 0 | 158146.5 |
| YARS2 | Q9Y2Z4 | 0 | 0 | 0 | 0 | 0 |
| YBX1 | P67809 | 0 | 3329084.5 | 2294933 | 1862704.1 | 1915650.2 |
| YBX3 | P16989 | 870174.25 | 0 | 1385453.2 | 1905492 | 734668.75 |
| YBX3 | P16989-2 | 870174.25 | 0 | 1385453.2 | 1905492 | 734668.75 |
| YES1 | P07947 | 0 | 0 | 0 | 0 | 0 |
| YIF1A | O95070 | 0 | 83498.42 | 0 | 0 | 0 |
| YIF1B | Q5BJH7-2 | 0 | 0 | 0 | 0 | 0 |
| YIF1B | Q5BJH7-3 | 0 | 0 | 0 | 0 | 0 |
| YIPF3 | Q9GZM5 | 29582.53 | 29845.56 | 0 | 0 | 0 |
| YIPF5 | Q969M3-3 | 0 | 0 | 0 | 0 | 0 |
| YJU2 | Q9BW85 | 0 | 0 | 0 | 0 | 0 |
| YKT6 | O15498 | 0 | 0 | 82436.4 | 0 | 0 |

| Gene | ID | s3_32 | s3_33 | s4_41 | s4_42 | s4_43 |
|---|---|---|---|---|---|---|
| YLPM1 | P49750-1 | 56920.945 | 64543.258 | 55898.625 | 0 | 0 |
| YME1L1 | Q96TA2-2 | 0 | 45036.832 | 0 | 0 | 0 |
| YOD1 | Q5VVQ6-2 | 0 | 0 | 0 | 0 | 0 |
| YTHDC1 | Q96MU7-2 | 0 | 0 | 0 | 0 | 0 |
| YTHDF2 | Q9Y5A9 | 0 | 0 | 0 | 0 | 0 |
| YTHDF3 | Q7Z739 | 0 | 0 | 0 | 0 | 0 |
| YWHAB | P31946 | 1013193.5 | 1624353.9 | 860527 | 1541372.4 | 756601.44 |
| YWHAB | P31946-2 | 0 | 42975.402 | 43574.29 | 0 | 45782.895 |
| YWHAE | P62258 | 4254999.348 | 3565343.06 | 3579668.335 | 4338929.883 | 3558994.99 |
| YWHAG | P61981 | 1582993.4 | 1515857.656 | 2234388.11 | 2810521.198 | 2154131.64 |
| YWHAH | Q04917 | 1196091.2 | 1341841.423 | 881328.69 | 1186061.09 | 1075654.794 |
| YWHAQ | P27348 | 1867047.395 | 2731523.825 | 1357937.46 | 1848331.4 | 1102862.467 |
| YWHAZ | P63104 | 2895183.534 | 4354073.02 | 2685404.79 | 3642199.82 | 1645219.94 |
| YY1 | P25490 | 0 | 0 | 0 | 0 | 0 |
| ZADH2 | Q8N4Q0 | 0 | 0 | 0 | 0 | 0 |
| ZBED6 | P86452 | 0 | 0 | 0 | 0 | 0 |
| ZBTB34 | Q8NCN2 | 0 | 27779.832 | 0 | 0 | 0 |
| ZBTB47 | Q9UFB7-2 | 0 | 0 | 0 | 0 | 0 |
| ZBTB8OS | Q8IWT0-2 | 0 | 0 | 0 | 0 | 0 |
| ZC3H11A | O75152 | 0 | 0 | 0 | 0 | 0 |
| ZC3H13 | Q5T200 | 0 | 0 | 0 | 0 | 0 |
| ZC3H14 | Q6PJT7-2 | 0 | 0 | 0 | 0 | 0 |
| ZC3H14 | Q6PJT7-10 | 0 | 0 | 0 | 0 | 0 |
| ZC3H15 | Q8WU90 | 0 | 0 | 0 | 0 | 0 |
| ZC3H18 | Q86VM9 | 83182.664 | 223294.1 | 0 | 0 | 65964.7 |
| ZC3H4 | Q9UPT8 | 0 | 35260.387 | 0 | 0 | 0 |
| ZC3H7A | Q8IWR0 | 0 | 0 | 0 | 0 | 0 |
| ZC3H7B | Q9UGR2 | 0 | 0 | 0 | 0 | 0 |
| ZC3HAV1 | Q7Z2W4-2 | 0 | 0 | 0 | 0 | 0 |
| ZC3HAV1L | Q96H79 | 216142.14 | 575734.866 | 274123.6 | 0 | 299871.62 |
| ZC3HAV1L | Q96H79-2 | 0 | 0 | 0 | 0 | 0 |
| ZC3HC1 | Q86WB0 | 0 | 0 | 0 | 0 | 63792.414 |
| ZCCHC3 | Q9NUD5 | 170459.656 | 102852.89 | 81539.83 | 58902.434 | 153590.01 |
| ZCCHC8 | Q6NZY4 | 0 | 0 | 0 | 0 | 75295.625 |
| ZCCHC8 | Q6NZY4-2 | 0 | 0 | 0 | 0 | 0 |
| ZCRB1 | Q8TBF4 | 0 | 0 | 0 | 0 | 0 |
| ZDHHC13 | Q8IUH4 | 0 | 0 | 0 | 0 | 0 |
| ZDHHC17 | Q8IUH5-2 | 0 | 0 | 0 | 0 | 0 |
| ZDHHC20 | Q5W0Z9-3 | 0 | 0 | 0 | 0 | 0 |
| ZDHHC3 | Q9NYG2-2 | 0 | 0 | 0 | 0 | 0 |
| ZEB1 | P37275-2 | 0 | 0 | 0 | 0 | 0 |
| ZEB2 | O60315-2 | 0 | 0 | 0 | 0 | 0 |
| ZFAND1 | Q8TCF1-3 | 0 | 0 | 0 | 0 | 0 |

| Gene | ID | s3_32 | s3_33 | s4_41 | s4_42 | s4_43 |
| --- | --- | --- | --- | --- | --- | --- |
| ZFHX2 | Q9C0A1 | 0 | 0 | 0 | 0 | 0 |
| ZFHX3 | Q15911-2 | 0 | 0 | 0 | 0 | 0 |
| ZFHX3 | Q15911 | 0 | 0 | 0 | 0 | 0 |
| ZFHX4 | Q86UP3-2 | 0 | 0 | 0 | 0 | 0 |
| ZFP36L1 | Q07352 | 0 | 0 | 0 | 0 | 0 |
| ZFP36L2 | P47974 | 0 | 0 | 0 | 0 | 0 |
| ZFP64 | Q9NTW7-3 | 0 | 0 | 0 | 0 | 0 |
| ZFPL1 | O95159 | 33650.816 | 34470.94 | 0 | 0 | 0 |
| ZFR | Q96KR1 | 38093.023 | 56109.047 | 0 | 0 | 0 |
| ZFY | P08048-2 | 0 | 0 | 0 | 0 | 0 |
| ZFYVE16 | Q7Z3T8 | 33926.14 | 0 | 0 | 0 | 71012.336 |
| ZFYVE19 | Q96K21 | 0 | 0 | 0 | 0 | 0 |
| ZFYVE21 | Q9BQ24-2 | 0 | 0 | 0 | 0 | 0 |
| ZGPAT | Q8N5A5-2 | 0 | 0 | 0 | 0 | 0 |
| ZHX1 | Q9UKY1 | 0 | 0 | 0 | 0 | 0 |
| ZKSCAN1 | P17029 | 0 | 0 | 0 | 0 | 0 |
| ZMAT2 | Q96NC0 | 0 | 0 | 0 | 0 | 0 |
| ZMIZ1 | Q9ULJ6 | 0 | 0 | 0 | 0 | 0 |
| ZMIZ2 | Q8NF64-2 | 0 | 0 | 0 | 0 | 0 |
| ZMPSTE24 | O75844 | 31948.412 | 37586.984 | 0 | 15700.046 | 0 |
| ZMYM2 | Q9UBW7 | 0 | 40553.64 | 0 | 0 | 0 |
| ZMYM3 | Q14202-2 | 0 | 0 | 0 | 0 | 0 |
| ZMYM4 | Q5VZL5-2 | 0 | 0 | 0 | 0 | 0 |
| ZMYM4 | Q5VZL5-4 | 0 | 0 | 0 | 0 | 0 |
| ZMYND8 | Q9ULU4-11 | 0 | 0 | 25215.79 | 0 | 0 |
| ZNF143 | P52747-2 | 0 | 0 | 0 | 0 | 0 |
| ZNF148 | Q9UQR1 | 0 | 51145.445 | 0 | 0 | 0 |
| ZNF185 | O15231-3 | 67546.17 | 287267.724 | 0 | 0 | 0 |
| ZNF185 | O15231-4 | 79860.43 | 296140.02 | 0 | 44918.1 | 0 |
| ZNF185 | O15231 | 77663.11 | 51465.35 | 0 | 43673.92 | 0 |
| ZNF185 | O15231-2 | 0 | 0 | 0 | 0 | 0 |
| ZNF207 | O43670-2 | 0 | 0 | 0 | 0 | 0 |
| ZNF22 | P17026 | 0 | 0 | 0 | 0 | 0 |
| ZNF24 | P17028 | 0 | 0 | 0 | 0 | 0 |
| ZNF280C | Q8ND82 | 0 | 0 | 0 | 0 | 0 |
| ZNF326 | Q5BKZ1 | 0 | 53521.94 | 0 | 0 | 0 |
| ZNF346 | Q9UL40-2 | 0 | 0 | 0 | 0 | 0 |
| ZNF362 | Q5T0B9 | 0 | 52350.066 | 0 | 0 | 0 |
| ZNF384 | Q8TF68-2 | 0 | 45650.547 | 0 | 0 | 0 |
| ZNF423 | Q2M1K9-2 | 0 | 0 | 0 | 0 | 0 |
| ZNF428 | Q96B54 | 0 | 0 | 0 | 0 | 0 |
| ZNF462 | Q96JM2-3 | 0 | 0 | 0 | 0 | 0 |
| ZNF503 | Q96F45-2 | 0 | 0 | 0 | 0 | 0 |

| Gene | ID | s3_32 | s3_33 | s4_41 | s4_42 | s4_43 |
|---|---|---|---|---|---|---|
| ZNF512 | Q96ME7-3 | 79755.805 | 309932.094 | 0 | 0 | 0 |
| ZNF512B | Q96KM6 | 0 | 0 | 0 | 0 | 0 |
| ZNF516 | Q92618 | 0 | 0 | 0 | 0 | 0 |
| ZNF521 | Q96K83 | 0 | 60818.195 | 0 | 0 | 0 |
| ZNF532 | Q9HCE3 | 0 | 0 | 0 | 0 | 0 |
| ZNF574 | Q6ZN55 | 0 | 0 | 0 | 0 | 0 |
| ZNF579 | Q8NAF0 | 0 | 0 | 0 | 0 | 0 |
| ZNF609 | O15014 | 0 | 0 | 0 | 0 | 0 |
| ZNF618 | Q5T7W0-2 | 0 | 0 | 0 | 0 | 0 |
| ZNF629 | Q9UEG4 | 0 | 0 | 0 | 0 | 0 |
| ZNF638 | Q14966-3 | 0 | 0 | 0 | 0 | 0 |
| ZNF638 | Q14966 | 57039.16 | 91764.04 | 0 | 0 | 0 |
| ZNF644 | Q9H582 | 0 | 0 | 0 | 0 | 0 |
| ZNF703 | Q9H7S9 | 0 | 0 | 0 | 0 | 0 |
| ZNF740 | Q8NDX6 | 0 | 0 | 0 | 0 | 0 |
| ZNF768 | Q9H5H4 | 0 | 0 | 0 | 0 | 0 |
| ZNF770 | Q6IQ21 | 0 | 0 | 0 | 0 | 0 |
| ZNF787 | Q6DD87 | 0 | 0 | 0 | 0 | 0 |
| ZNF830 | Q96NB3 | 0 | 0 | 0 | 0 | 0 |
| ZPR1 | O75312 | 0 | 0 | 0 | 0 | 0 |
| ZRANB2 | O95218-2 | 0 | 0 | 0 | 0 | 0 |
| ZSCAN18 | Q8TBC5-2 | 0 | 0 | 0 | 0 | 0 |
| ZSCAN23 | Q3MJ62 | 0 | 0 | 0 | 0 | 0 |
| ZW10 | O43264-2 | 31478.367 | 28005.457 | 0 | 0 | 0 |
| ZYX | Q15942 | 62923.754 | 30260.582 | 73146.68 | 215492.31 | 118037.46 |
| ZZEF1 | O43149 | 0 | 0 | 0 | 0 | 0 |
| ZZEF1 | O43149-3 | 0 | 0 | 0 | 0 | 0 |

| Gene | ID | s4_44 | s4_45 |
|---|---|---|---|
| A1BG | P04217 | 200701.73 | 0 |
| A1BG | P04217-2 | 0 | 0 |
| A2M | P01023 | 1399782.85 | 1179488.04 |
| A2ML1 | A8K2U0 | 0 | 0 |
| AAAS | Q9NRG9-2 | 0 | 0 |
| AAAS | Q9NRG9 | 0 | 0 |
| AADACL4 | Q5VUY2 | 0 | 0 |
| AAGAB | Q6PD74 | 0 | 0 |
| AAK1 | Q2M2I8-2 | 0 | 0 |
| AAMDC | Q9H7C9 | 0 | 0 |
| AAMDC | Q9H7C9-2 | 0 | 0 |
| AAMP | Q13685 | 83331.53 | 0 |
| AAR2 | Q9Y312 | 0 | 0 |
| AARS1 | P49588 | 266920.16 | 0 |
| AARS1 | P49588-2 | 0 | 0 |
| AARS2 | Q5JTZ9 | 0 | 0 |
| AARSD1 | Q9BTE6-3 | 175689.89 | 0 |
| AASDHPPT | Q9NRN7 | 175822.44 | 0 |
| AASS | Q9UDR5 | 97021.49 | 0 |
| AATF | Q9NY61 | 0 | 0 |
| ABAT | P80404 | 0 | 0 |
| ABCA8 | O94911-3 | 0 | 0 |
| ABCB6 | Q9NP58-4 | 86312.234 | 0 |
| ABCB7 | O75027-2 | 0 | 0 |
| ABCB8 | Q9NUT2-2 | 0 | 0 |
| ABCC1 | P33527-2 | 0 | 0 |
| ABCC9 | O60706-2 | 0 | 0 |
| ABCD1 | P33897 | 0 | 0 |
| ABCD3 | P28288 | 0 | 0 |
| ABCE1 | P61221 | 366619.79 | 46716.625 |
| ABCF1 | Q8NE71-2 | 133334.31 | 0 |
| ABCF2 | Q9UG63-2 | 0 | 0 |
| ABCF3 | Q9NUQ8 | 0 | 0 |
| ABCF3 | Q9NUQ8-2 | 0 | 0 |
| ABHD10 | Q9NUJ1 | 195809.31 | 639968.5 |
| ABHD10 | Q9NUJ1-3 | 0 | 0 |
| ABHD11 | Q8NFV4-4 | 0 | 0 |
| ABHD12 | Q8N2K0-2 | 0 | 0 |
| ABHD14B | Q96IU4 | 86338.586 | 0 |
| ABHD16A | O95870-2 | 0 | 0 |
| ABI1 | Q8IZP0-10 | 0 | 0 |
| ABI1 | Q8IZP0-11 | 0 | 0 |
| ABI2 | Q9NYB9-2 | 0 | 0 |

| Gene | ID | s4_44 | s4_45 |
|---|---|---|---|
| ABI3BP | Q7Z7G0 | 270836.64 | 111125.13 |
| ABLIM1 | O14639-2 | 0 | 0 |
| ABLIM2 | Q6H8Q1-9 | 0 | 0 |
| ABLIM2 | Q6H8Q1-2 | 0 | 0 |
| ABLIM3 | O94929-2 | 0 | 0 |
| ABLIM3 | O94929 | 53541.254 | 62089.875 |
| ABR | Q12979-2 | 0 | 0 |
| ABRA | Q8N0Z2 | 0 | 0 |
| ABRACL | Q9P1F3 | 106090.85 | 0 |
| ABRAXAS2 | Q15018 | 0 | 0 |
| ACAA1 | P09110 | 0 | 0 |
| ACAA1 | P09110-2 | 0 | 0 |
| ACAA2 | P42765 | 627270.1 | 584565.25 |
| ACACA | Q13085-2 | 0 | 0 |
| ACACA | Q13085 | 0 | 0 |
| ACACB | O00763-2 | 0 | 0 |
| ACAD8 | Q9UKU7 | 116305.68 | 0 |
| ACAD8 | Q9UKU7-3 | 0 | 0 |
| ACAD9 | Q9H845 | 0 | 0 |
| ACADM | P11310-2 | 449638.12 | 425207.16 |
| ACADS | P16219 | 231922.72 | 0 |
| ACADSB | P45954-2 | 88697.78 | 0 |
| ACADVL | P49748-3 | 220691.17 | 0 |
| ACAN | P16112-2 | 0 | 58953.48 |
| ACAN | P16112 | 0 | 58953.48 |
| ACAP2 | Q15057 | 0 | 0 |
| ACAT1 | P24752 | 429823.8 | 798822.94 |
| ACAT1 | P24752-2 | 0 | 0 |
| ACAT2 | Q9BWD1 | 526085.3 | 133169.39 |
| ACBD3 | Q9H3P7 | 0 | 0 |
| ACHE | P22303 | 0 | 0 |
| ACIN1 | Q9UKV3 | 126302.086 | 0 |
| ACLY | P53396-2 | 289325.9 | 0 |
| ACO1 | P21399 | 553319.9 | 366404.1 |
| ACO2 | Q99798 | 590485.56 | 1512534.5 |
| ACOT1 | Q86TX2 | 147936.66 | 0 |
| ACOT13 | Q9NPJ3-2 | 130474.67 | 0 |
| ACOT2 | P49753 | 150415.58 | 0 |
| ACOT7 | O00154-4 | 0 | 0 |
| ACOT9 | Q9Y305-2 | 465202.66 | 0 |
| ACOX1 | Q15067 | 0 | 0 |
| ACOX3 | O15254-2 | 0 | 0 |
| ACP1 | P24666 | 307071.4 | 0 |

| Gene | ID | s4_44 | s4_45 |
| --- | --- | --- | --- |
| ACP1 | P24666-2 | 307877.1 | 0 |
| ACP2 | P11117 | 0 | 0 |
| ACP3 | P15309-2 | 0 | 0 |
| ACSF2 | Q96CM8-2 | 115643.25 | 0 |
| ACSF3 | Q4G176 | 0 | 0 |
| ACSL1 | P33121 | 0 | 0 |
| ACSL3 | O95573 | 57486.64 | 0 |
| ACSS1 | Q9NUB1-2 | 0 | 0 |
| ACSS2 | Q9NR19-2 | 0 | 0 |
| ACSS3 | Q9H6R3 | 0 | 0 |
| ACTA1 | P68133 | 103935033.9 | 116500219.3 |
| ACTA2 | P62736 | 122490264 | 169871327.5 |
| ACTB | P60709 | 103611445.8 | 158470442.2 |
| ACTBL2 | Q562R1 | 7958690.3 | 70366782.06 |
| ACTC1 | P68032 | 121789363 | 171261669.2 |
| ACTG1 | P63261 | 102074031.3 | 155832258.2 |
| ACTG2 | P63267 | 124919246 | 172910475.7 |
| ACTG2 | P63267-2 | 8902085 | 5218319.5 |
| ACTL6A | O96019 | 176776.22 | 38809.97 |
| ACTN1 | P12814 | 5905728.64 | 6321636.97 |
| ACTN1 | P12814-2 | 5923925.84 | 6325248.41 |
| ACTN2 | P35609 | 9363680.24 | 8768267.28 |
| ACTN2 | P35609-2 | 9334620.9 | 8869071.34 |
| ACTN3 | Q08043 | 3601339.2 | 2588926.87 |
| ACTN4 | O43707 | 3856870.34 | 3427859.25 |
| ACTR10 | Q9NZ32 | 208780.03 | 0 |
| ACTR1A | P61163 | 495408.454 | 724070.3 |
| ACTR1B | P42025 | 369509.6 | 644707.9 |
| ACTR2 | P61160-2 | 418362.68 | 0 |
| ACTR2 | P61160 | 0 | 0 |
| ACTR3 | P61158 | 944274.7 | 629144.92 |
| ACTR6 | Q9GZN1-2 | 0 | 0 |
| ACY1 | Q03154 | 0 | 0 |
| ACY1 | Q03154-3 | 0 | 0 |
| ACYP1 | P07311 | 0 | 0 |
| ACYP2 | P14621 | 0 | 0 |
| ADAM10 | O14672 | 302168.9 | 0 |
| ADAM22 | Q9P0K1-2 | 0 | 0 |
| ADAM9 | Q13443-2 | 0 | 0 |
| ADAMTSL1 | Q8N6G6 | 0 | 0 |
| ADAMTSL4 | Q6UY14-2 | 0 | 0 |
| ADAR | P55265-4 | 0 | 0 |
| ADAR | P55265-2 | 0 | 0 |

| Gene | ID | s4_44 | s4_45 |
| --- | --- | --- | --- |
| ADCY2 | Q08462-2 | 0 | 0 |
| ADCY6 | O43306-2 | 0 | 0 |
| ADD1 | P35611-3 | 228707.39 | 0 |
| ADD1 | P35611-2 | 23710.023 | 45509.875 |
| ADD2 | P35612 | 0 | 0 |
| ADD2 | P35612-2 | 0 | 0 |
| ADD3 | Q9UEY8-2 | 344893.72 | 74663.57 |
| ADGRA2 | Q96PE1-2 | 0 | 0 |
| ADGRB2 | O60241-2 | 0 | 0 |
| ADGRE5 | P48960-2 | 113307.73 | 38985.59 |
| ADGRG2 | Q8IZP9-10 | 0 | 0 |
| ADGRL1 | O94910-2 | 0 | 0 |
| ADGRL2 | O95490-2 | 0 | 0 |
| ADGRL3 | Q9HAR2-2 | 0 | 0 |
| ADH1 | P00330 | 842612.353 | 2835242.65 |
| ADH1B | P00325 | 74899.3 | 0 |
| ADH5 | P11766 | 413200.25 | 713375.5 |
| ADHFE1 | Q8IWW8 | 0 | 0 |
| ADI1 | Q9BV57 | 109583.41 | 0 |
| ADIPOQ | Q15848 | 0 | 0 |
| ADIRF | Q15847 | 0 | 0 |
| ADK | P55263-2 | 257025.3 | 0 |
| ADNP | Q9H2P0 | 0 | 0 |
| ADPGK | Q9BRR6-2 | 0 | 0 |
| ADPRHL1 | Q8NDY3 | 601319.8 | 839054.7 |
| ADPRHL1 | Q8NDY3-2 | 46235.91 | 0 |
| ADPRM | Q3LIE5-3 | 0 | 0 |
| ADPRS | Q9NX46 | 162607.42 | 0 |
| ADRM1 | Q16186 | 0 | 0 |
| ADSL | P30566 | 362324.9 | 738691.5 |
| ADSS1 | Q8N142 | 292233.84 | 0 |
| ADSS1 | Q8N142-2 | 0 | 0 |
| ADSS2 | P30520 | 0 | 0 |
| AEBP1 | Q8IUX7 | 0 | 416904.3 |
| AEBP1 | Q8IUX7-2 | 0 | 0 |
| AFAP1 | Q8N556-2 | 0 | 0 |
| AFAP1L1 | Q8TED9-2 | 46560.047 | 51983.14 |
| AFAP1L2 | Q8N4X5-2 | 0 | 0 |
| AFDN | P55196-1 | 0 | 0 |
| AFG3L2 | Q9Y4W6 | 46566.75 | 48706.133 |
| AFM | P43652 | 0 | 0 |
| AFP | P02771 | 4144985.938 | 4228716.554 |
| AGA | P20933 | 0 | 0 |

| Gene | ID | s4_44 | s4_45 |
| --- | --- | --- | --- |
| AGAP1 | Q9UPQ3-2 | 0 | 0 |
| AGAP3 | Q96P47-2 | 0 | 0 |
| AGFG1 | P52594-2 | 72793.67 | 75745.83 |
| AGK | Q53H12 | 91957.34 | 85978.8 |
| AGL | P35573 | 748785.514 | 427706.94 |
| AGMAT | Q9BSE5 | 0 | 0 |
| AGO1 | Q9UL18 | 0 | 0 |
| AGO2 | Q9UKV8-2 | 145018.02 | 33053.914 |
| AGPAT1 | Q99943 | 0 | 0 |
| AGPAT3 | Q9NRZ7-2 | 0 | 0 |
| AGPAT4 | Q9NRZ5 | 0 | 0 |
| AGPAT5 | Q9NUQ2 | 58504.48 | 53368.97 |
| AGPS | O00116 | 0 | 0 |
| AGR2 | O95994 | 0 | 0 |
| AGRN | O00468-3 | 91329.67 | 0 |
| AGRN | O00468-6 | 108666.39 | 110420.516 |
| AGRN | O00468-2 | 0 | 0 |
| AGT | P01019 | 351289.1 | 697689.8 |
| AGTRAP | Q6RW13-2 | 0 | 0 |
| AHCTF1 | Q8WYP5-2 | 0 | 54988.129 |
| AHCY | P23526 | 2253330.8 | 471664.78 |
| AHCYL1 | O43865 | 124697.47 | 0 |
| AHCYL1 | O43865-2 | 0 | 0 |
| AHCYL2 | Q96HN2-2 | 0 | 0 |
| AHDC1 | Q5TGY3 | 0 | 0 |
| AHNAK | Q09666 | 1022977.63 | 1192205.108 |
| AHNAK2 | Q8IVF2-3 | 220159.35 | 65571.734 |
| AHR | P35869 | 0 | 0 |
| AHSA1 | O95433 | 431227.1 | 514166.88 |
| AHSA1 | O95433-2 | 0 | 0 |
| AHSG | P02765 | 789529.2 | 875245.56 |
| AIDA | Q96BJ3 | 98912.055 | 0 |
| AIF1 | P55008-2 | 0 | 0 |
| AIF1L | Q9BQI0-2 | 82730.8 | 0 |
| AIFM1 | O95831-3 | 0 | 0 |
| AIFM1 | O95831 | 60186.31 | 60264.215 |
| AIMP1 | Q12904-2 | 85948.26 | 334835.3 |
| AIMP2 | Q13155 | 181976 | 0 |
| AIP | O00170 | 0 | 0 |
| AK1 | P00568 | 8307569.44 | 6443581.305 |
| AK2 | P54819-2 | 214492.03 | 0 |
| AK3 | Q9UIJ7 | 0 | 0 |
| AK3 | Q9UIJ7-2 | 0 | 0 |

| Gene | ID | s4_44 | s4_45 |
| --- | --- | --- | --- |
| AKAP1 | Q92667 | 17862.803 | 15973.771 |
| AKAP10 | O43572 | 0 | 0 |
| AKAP12 | Q02952 | 900736.766 | 982799.19 |
| AKAP12 | Q02952-2 | 0 | 0 |
| AKAP13 | Q12802-2 | 0 | 0 |
| AKAP17A | Q02040-2 | 0 | 0 |
| AKAP2 | Q9Y2D5-6 | 273841.7 | 360771.9 |
| AKAP2 | Q9Y2D5-4 | 82990.234 | 113061.28 |
| AKAP6 | Q13023 | 47641.242 | 54620.66 |
| AKAP8 | O43823 | 0 | 0 |
| AKAP8L | Q9ULX6 | 0 | 38768.363 |
| AKAP9 | Q99996-1 | 43207.08 | 47679.555 |
| AKAP9 | Q99996-3 | 0 | 0 |
| AKR1A1 | P14550 | 390686.75 | 645309.6 |
| AKR1B1 | P15121 | 614946.06 | 806122 |
| AKR1B15 | C9JRZ8-2 | 0 | 0 |
| AKR1C1 | Q04828 | 0 | 0 |
| AKR1C2 | P52895 | 0 | 0 |
| AKR1C3 | P42330 | 0 | 0 |
| AKR7A2 | O43488 | 187305.62 | 0 |
| AKT1 | P31749 | 143147.95 | 0 |
| AKT1 | P31749-2 | 0 | 0 |
| AKT1S1 | Q96B36-3 | 0 | 0 |
| AKT2 | P31751 | 154007.3 | 0 |
| AKT3 | Q9Y243-2 | 0 | 0 |
| ALAD | P13716 | 0 | 0 |
| ALB | P02768 | 42824209.79 | 117750125 |
| ALB | P02769 | 327066.1 | 5219766.146 |
| ALCAM | Q13740-2 | 0 | 0 |
| ALDH16A1 | Q8IZ83-3 | 0 | 0 |
| ALDH18A1 | P54886 | 181481.2 | 0 |
| ALDH18A1 | P54886-2 | 0 | 0 |
| ALDH1A1 | P00352 | 468037.1 | 1004553.9 |
| ALDH1A2 | O94788 | 232949.56 | 453284.2 |
| ALDH1A2 | O94788-2 | 0 | 0 |
| ALDH1A3 | P47895 | 0 | 0 |
| ALDH1B1 | P30837 | 177082.05 | 0 |
| ALDH1L1 | O75891-3 | 0 | 0 |
| ALDH1L2 | Q3SY69 | 67010.26 | 0 |
| ALDH2 | P05091 | 169083.34 | 0 |
| ALDH2 | P05091-2 | 0 | 0 |
| ALDH3A2 | P51648-2 | 0 | 0 |
| ALDH4A1 | P30038 | 0 | 0 |

| Gene | ID | s4_44 | s4_45 |
| --- | --- | --- | --- |
| ALDH4A1 | P30038-2 | 0 | 0 |
| ALDH5A1 | P51649 | 0 | 0 |
| ALDH5A1 | P51649-2 | 0 | 0 |
| ALDH6A1 | Q02252-2 | 132249.3 | 0 |
| ALDH7A1 | P49419-2 | 334260.1 | 0 |
| ALDH9A1 | P49189 | 351273.47 | 0 |
| ALDH9A1 | P49189-2 | 0 | 0 |
| ALDOA | P00883 | 10494087.59 | 21216361.6 |
| ALDOA | P04075 | 14165027.67 | 24435857.89 |
| ALDOA | P04075-2 | 14301071.08 | 24573407.77 |
| ALDOB | P05062 | 0 | 0 |
| ALDOC | P09972 | 3077030.23 | 6966721.01 |
| ALG1 | Q9BT22 | 0 | 0 |
| ALG11 | Q2TAA5 | 0 | 0 |
| ALG12 | Q9BV10 | 0 | 0 |
| ALG2 | Q9H553 | 0 | 0 |
| ALG3 | Q92685-2 | 0 | 0 |
| ALG6 | Q9Y672 | 0 | 0 |
| ALG9 | Q9H6U8-2 | 0 | 0 |
| ALG9 | Q9H6U8-3 | 0 | 0 |
| ALKBH4 | Q9NXW9 | 0 | 0 |
| ALKBH5 | Q6P6C2-1 | 0 | 0 |
| ALOX12B | O75342 | 0 | 0 |
| ALPK3 | Q96L96 | 33078.38 | 0 |
| ALPL | P05186 | 0 | 0 |
| ALPL | P05186-2 | 0 | 0 |
| ALS2 | Q96Q42 | 0 | 0 |
| ALX4 | Q9H161 | 0 | 0 |
| ALYREF | Q86V81 | 234446.19 | 465084.22 |
| AMBP | P02760 | 187340.16 | 0 |
| AMFR | Q9UKV5 | 0 | 0 |
| AMPD1 | P23109-2 | 196228.21 | 64906.85 |
| AMPD2 | Q01433 | 0 | 0 |
| AMPH | P49418-2 | 0 | 0 |
| ANAPC1 | Q9H1A4 | 0 | 0 |
| ANAPC16 | Q96DE5 | 0 | 0 |
| ANAPC2 | Q9UJX6-2 | 0 | 0 |
| ANAPC4 | Q9UJX5-2 | 0 | 0 |
| ANAPC5 | Q9UJX4-3 | 0 | 0 |
| ANAPC7 | Q9UJX3-2 | 0 | 0 |
| ANG | P03950 | 0 | 0 |
| ANGPTL2 | Q9UKU9 | 0 | 36518.566 |
| ANGPTL6 | Q8NI99 | 0 | 0 |

| Gene | ID | s4_44 | s4_45 |
| --- | --- | --- | --- |
| ANGPTL7 | O43827 | 0 | 0 |
| ANK1 | P16157-17 | 0 | 0 |
| ANK1 | P16157-3 | 100716.016 | 0 |
| ANK2 | Q01484 | 405572.5 | 60483.965 |
| ANK2 | Q01484-7 | 282975.278 | 126943.615 |
| ANK2 | Q01484-5 | 84687.04 | 94305.37 |
| ANK3 | Q12955 | 305371.534 | 58715.25 |
| ANKFY1 | Q9P2R3-4 | 125288.9 | 0 |
| ANKFY1 | Q9P2R3-2 | 0 | 0 |
| ANKHD1 | Q8IWZ3-4 | 62001.023 | 65436.79 |
| ANKHD1 | Q8IWZ3-3 | 0 | 0 |
| ANKMY2 | Q8IV38 | 87080.05 | 0 |
| ANKRD13A | Q8IZ07 | 75925.016 | 0 |
| ANKRD17 | O75179-2 | 63265.75 | 65457.355 |
| ANKRD2 | Q9GZV1 | 172426.31 | 0 |
| ANKRD2 | Q9GZV1-2 | 0 | 0 |
| ANKRD27 | Q96NW4 | 0 | 0 |
| ANKRD28 | O15084-1 | 0 | 0 |
| ANKRD6 | Q9Y2G4-1 | 0 | 0 |
| ANKS1A | Q92625 | 38798.31 | 0 |
| ANLN | Q9NQW6-2 | 0 | 0 |
| ANO10 | Q9NW15-5 | 0 | 0 |
| ANO6 | Q4KMQ2-2 | 0 | 0 |
| ANP32A | P39687 | 1148286.5 | 2317145.5 |
| ANP32B | Q92688-2 | 853505.44 | 2615747.5 |
| ANP32E | Q9BTT0 | 632534.56 | 307578.97 |
| ANPEP | P15144 | 0 | 0 |
| ANTXR2 | P58335-4 | 0 | 0 |
| ANXA1 | P04083 | 896811 | 2059550.03 |
| ANXA11 | P50995-2 | 259332.01 | 489682.6 |
| ANXA2 | P07355 | 2206088.04 | 5763451.93 |
| ANXA3 | P12429 | 0 | 0 |
| ANXA4 | P09525 | 206045.66 | 248191.31 |
| ANXA5 | P08758 | 1113885.4 | 1646424 |
| ANXA6 | P08133 | 3461229.695 | 4471157.8 |
| ANXA7 | P20073-2 | 185556.096 | 65112.293 |
| ANXA8 | P13928 | 0 | 0 |
| ANXA8 | P13928-3 | 0 | 0 |
| ANXA8L1 | Q5VT79 | 0 | 0 |
| AOC3 | Q16853 | 0 | 0 |
| AOC3 | Q16853-2 | 0 | 0 |
| AP1B1 | Q10567-3 | 223057.95 | 0 |
| AP1B1 | Q10567-2 | 120031.244 | 161533.485 |

| Gene | ID | s4_44 | s4_45 |
| --- | --- | --- | --- |
| AP1G1 | O43747-2 | 0 | 0 |
| AP1M1 | Q9BXS5-2 | 0 | 0 |
| AP1S1 | P61966 | 0 | 0 |
| AP1S2 | P56377 | 0 | 0 |
| AP2A1 | O95782-2 | 417924.14 | 81303.08 |
| AP2A2 | O94973-2 | 504565.78 | 0 |
| AP2A2 | O94973 | 106029.23 | 125049.36 |
| AP2B1 | P63010-2 | 359253.97 | 662695.93 |
| AP2M1 | Q96CW1-2 | 316119.384 | 89794.29 |
| AP2S1 | P53680 | 220991.932 | 26900.611 |
| AP2S1 | P53680-2 | 37611.63 | 0 |
| AP3B1 | O00203 | 183508.86 | 0 |
| AP3B1 | O00203-3 | 0 | 0 |
| AP3D1 | O14617-5 | 176375.34 | 0 |
| AP3D1 | O14617-2 | 0 | 0 |
| AP3D1 | O14617-4 | 0 | 0 |
| AP3M1 | Q9Y2T2 | 107629.664 | 0 |
| AP3M2 | P53677-2 | 0 | 0 |
| AP3S1 | Q92572 | 0 | 0 |
| APAF1 | O14727-4 | 0 | 0 |
| APCS | P02743 | 0 | 0 |
| APEH | P13798 | 185998.6 | 0 |
| APEX1 | P27695 | 555208.75 | 372391.34 |
| API5 | Q9BZZ5-2 | 175953.56 | 0 |
| APIP | Q96GX9-3 | 0 | 0 |
| APMAP | Q9HDC9 | 390485.165 | 51685.957 |
| APMAP | Q9HDC9-2 | 0 | 0 |
| APOA1 | P02647 | 2283886.17 | 3347480 |
| APOA2 | P02652 | 180102.55 | 0 |
| APOA4 | P06727 | 0 | 0 |
| APOB | P04114 | 260102.39 | 0 |
| APOBEC2 | Q9Y235 | 9220381 | 11607460 |
| APOBEC3A | P31941-2 | 0 | 0 |
| APOBEC3B | Q9UH17 | 0 | 0 |
| APOC2 | P02655 | 0 | 0 |
| APOC3 | P02656 | 0 | 0 |
| APOD | P05090 | 0 | 0 |
| APOE | P02649 | 133705.34 | 0 |
| APOH | P02749 | 393214.16 | 565176.5 |
| APOL1 | O14791-2 | 0 | 0 |
| APOL4 | Q9BPW4-2 | 0 | 0 |
| APOM | O95445 | 0 | 0 |
| APOO | Q9BUR5 | 0 | 0 |

| Gene | ID | s4_44 | s4_45 |
| --- | --- | --- | --- |
| APOO | Q9BUR5-2 | 0 | 0 |
| APOOL | Q6UXV4 | 66794.664 | 74341.125 |
| APP | P05067-10 | 0 | 0 |
| APPL1 | Q9UKG1 | 81961.65 | 219646.44 |
| APPL2 | Q8NEU8-3 | 0 | 0 |
| APRT | P07741 | 330021.9 | 409934.12 |
| AQP1 | P29972 | 0 | 0 |
| AQP1 | P29972-2 | 0 | 0 |
| AQP4 | P55087-2 | 0 | 0 |
| AQR | O60306 | 0 | 0 |
| ARAF | P10398 | 0 | 0 |
| ARAP1 | Q96P48-1 | 0 | 0 |
| ARCN1 | P48444 | 389213.53 | 949711.75 |
| ARF3 | P61204 | 1581490.8 | 1503101.8 |
| ARF4 | P18085 | 1950904.9 | 1632578.8 |
| ARF5 | P84085 | 1628233.6 | 1481137 |
| ARF6 | P62330 | 249361.72 | 0 |
| ARFGAP1 | Q8N6T3-3 | 0 | 0 |
| ARFGAP1 | Q8N6T3-2 | 0 | 0 |
| ARFGAP2 | Q8N6H7 | 0 | 44752.066 |
| ARFGAP3 | Q9NP61-2 | 43304.555 | 53170.625 |
| ARFGEF1 | Q9Y6D6 | 0 | 0 |
| ARFGEF2 | Q9Y6D5 | 0 | 0 |
| ARFIP1 | P53367-2 | 0 | 0 |
| ARFIP2 | P53365-2 | 0 | 0 |
| ARFRP1 | Q13795-2 | 0 | 0 |
| ARG1 | P05089-2 | 0 | 0 |
| ARHGAP1 | Q07960 | 409204.38 | 292579.53 |
| ARHGAP17 | Q68EM7 | 117979.664 | 0 |
| ARHGAP17 | Q68EM7-2 | 0 | 0 |
| ARHGAP18 | Q8N392-2 | 0 | 0 |
| ARHGAP24 | Q8N264-2 | 0 | 0 |
| ARHGAP28 | Q9P2N2 | 0 | 0 |
| ARHGAP35 | Q9NRY4 | 0 | 0 |
| ARHGDIA | P52565 | 792855.3 | 1554034.2 |
| ARHGDIB | P52566 | 293688.16 | 0 |
| ARHGEF1 | Q92888-3 | 0 | 0 |
| ARHGEF1 | Q92888-2 | 0 | 0 |
| ARHGEF10 | O15013-4 | 0 | 0 |
| ARHGEF11 | O15085-2 | 0 | 0 |
| ARHGEF12 | Q9NZN5-2 | 0 | 0 |
| ARHGEF18 | Q6ZSZ5-1 | 0 | 0 |
| ARHGEF2 | Q92974-2 | 175195.92 | 47127.51 |

| Gene | ID | s4_44 | s4_45 |
| --- | --- | --- | --- |
| ARHGEF40 | Q8TER5-3 | 0 | 0 |
| ARHGEF6 | Q15052 | 68662.05 | 0 |
| ARHGEF6 | Q15052-2 | 0 | 0 |
| ARHGEF7 | Q14155-1 | 279103.045 | 44916.914 |
| ARHGEF7 | Q14155-3 | 0 | 38717.938 |
| ARID1A | O14497-2 | 0 | 0 |
| ARID1A | O14497 | 0 | 0 |
| ARID1B | Q8NFD5-2 | 0 | 0 |
| ARID3A | Q99856 | 0 | 0 |
| ARID3B | Q8IVW6-3 | 0 | 0 |
| ARIH1 | Q9Y4X5 | 0 | 0 |
| ARL1 | P40616-2 | 147219.22 | 0 |
| ARL1 | P40616 | 0 | 0 |
| ARL14EP | Q8N8R7 | 0 | 0 |
| ARL2 | P36404 | 84665.97 | 0 |
| ARL2 | P36404-2 | 0 | 0 |
| ARL2BP | Q9Y2Y0-2 | 0 | 0 |
| ARL3 | P36405 | 530639.06 | 0 |
| ARL6IP4 | Q66PJ3 | 0 | 0 |
| ARL6IP5 | O75915 | 346320.366 | 66897.62 |
| ARL6IP6 | Q8N6S5 | 0 | 0 |
| ARL8A | Q96BM9 | 280766.25 | 0 |
| ARL8B | Q9NVJ2 | 280726.97 | 0 |
| ARMC1 | Q9NVT9 | 0 | 0 |
| ARMC10 | Q8N2F6-2 | 0 | 0 |
| ARMC6 | Q6NXE6-2 | 45882.758 | 0 |
| ARMC8 | Q8IUR7-2 | 0 | 0 |
| ARMCX1 | Q9P291 | 0 | 0 |
| ARMCX2 | Q7L311 | 236009.479 | 155244.261 |
| ARMCX3 | Q9UH62 | 156739.82 | 46480.17 |
| ARMT1 | Q9H993 | 285644.88 | 0 |
| ARPC1A | Q92747 | 238006.62 | 0 |
| ARPC1B | O15143 | 226647.53 | 0 |
| ARPC2 | O15144 | 229911.1 | 0 |
| ARPC3 | O15145 | 0 | 0 |
| ARPC4 | P59998-3 | 601496.1 | 0 |
| ARPC5 | O15511 | 258829.86 | 0 |
| ARPC5 | O15511-2 | 0 | 0 |
| ARPC5L | Q9BPX5 | 168295.22 | 0 |
| ARPIN | Q7Z6K5-2 | 0 | 0 |
| ARRB1 | P49407-2 | 63223.836 | 0 |
| ARSA | P15289-2 | 0 | 0 |
| ARSB | P15848 | 0 | 0 |

| Gene | ID | s4_44 | s4_45 |
|---|---|---|---|
| ARSK | Q6UWY0 | 0 | 0 |
| ART3 | Q13508 | 0 | 0 |
| ART3 | Q13508-2 | 0 | 0 |
| ARVCF | O00192-2 | 62224.438 | 62302.28 |
| ARX | Q96QS3 | 0 | 0 |
| AS3MT | Q9HBK9-2 | 0 | 0 |
| ASAH1 | Q13510-2 | 346140.28 | 420297.28 |
| ASAP1 | Q9ULH1-2 | 0 | 0 |
| ASAP2 | O43150-2 | 0 | 0 |
| ASAP3 | Q8TDY4-3 | 0 | 0 |
| ASB5 | Q8WWX0-2 | 0 | 0 |
| ASB9 | Q96DX5-2 | 0 | 0 |
| ASCC3 | Q8N3C0 | 0 | 0 |
| ASF1A | Q9Y294 | 0 | 0 |
| ASH2L | Q9UBL3 | 0 | 0 |
| ASH2L | Q9UBL3-2 | 0 | 0 |
| ASMTL | O95671 | 198571.72 | 0 |
| ASMTL | O95671-2 | 0 | 0 |
| ASNS | P08243-2 | 0 | 0 |
| ASPA | P45381 | 0 | 0 |
| ASPH | Q12797-10 | 599102.603 | 62580.773 |
| ASPH | Q12797-3 | 0 | 0 |
| ASPN | Q9BXN1 | 258934.757 | 292694.34 |
| ASPRV1 | Q53RT3 | 0 | 0 |
| ASPSCR1 | Q9BZE9-2 | 0 | 0 |
| ASS1 | P00966 | 0 | 0 |
| ATAD1 | Q8NBU5 | 42304.547 | 30535.271 |
| ATAD3A | Q9NVI7-2 | 77991.94 | 83543.8 |
| ATAD3B | Q5T9A4 | 65903.34 | 74113.234 |
| ATF2 | P15336-2 | 0 | 0 |
| ATF7 | P17544-2 | 0 | 0 |
| ATF7IP | Q6VMQ6-2 | 0 | 0 |
| ATG16L1 | Q676U5-2 | 0 | 0 |
| ATG3 | Q9NT62 | 0 | 283070.75 |
| ATG4A | Q8WYN0-2 | 0 | 0 |
| ATG4B | Q9Y4P1-2 | 147536.05 | 0 |
| ATG5 | Q9H1Y0 | 0 | 0 |
| ATG7 | O95352 | 0 | 0 |
| ATG7 | O95352-2 | 0 | 0 |
| ATG9A | Q7Z3C6 | 0 | 0 |
| ATIC | P31939 | 420443.66 | 446430.12 |
| ATIC | P31939-2 | 0 | 0 |
| ATL2 | Q8NHH9-2 | 0 | 0 |

| Gene | ID | s4_44 | s4_45 |
| --- | --- | --- | --- |
| ATL3 | Q6DD88 | 156366.92 | 0 |
| ATM | Q13315 | 0 | 0 |
| ATOX1 | O00244 | 73873.3 | 0 |
| ATP11C | Q8NB49-2 | 0 | 0 |
| ATP12A | P54707-2 | 0 | 0 |
| ATP13A1 | Q9HD20 | 25067.389 | 27941.918 |
| ATP1A1 | P05023-3 | 155444.595 | 51924.76 |
| ATP1A2 | P50993 | 150670.482 | 43461.38 |
| ATP1A4 | Q13733 | 0 | 0 |
| ATP1B1 | P05026-2 | 0 | 0 |
| ATP1B3 | P54709 | 0 | 0 |
| ATP1B4 | Q9UN42-2 | 473016.102 | 507894.33 |
| ATP2A1 | O14983-2 | 2029424.52 | 1761649.767 |
| ATP2A1 | O14983 | 1147242.9 | 874302.1 |
| ATP2A2 | P16615-2 | 2568987.33 | 2644864.426 |
| ATP2A2 | P16615-3 | 542449.2 | 558627.5 |
| ATP2A3 | Q93084-2 | 2142850.75 | 1820988.5 |
| ATP2B1 | P20020-1 | 373212.962 | 68147.68 |
| ATP2B4 | P23634-6 | 235098.45 | 0 |
| ATP2B4 | P23634-2 | 47950.887 | 63891.547 |
| ATP2C1 | P98194-2 | 0 | 0 |
| ATP4A | P20648 | 0 | 0 |
| ATP5F1A | P25705 | 3503925.847 | 3357522.92 |
| ATP5F1B | P06576 | 3917220.08 | 6375585.15 |
| ATP5F1C | P36542 | 243100.61 | 0 |
| ATP5F1C | P36542-2 | 55662.54 | 53595.152 |
| ATP5F1D | P30049 | 111290.93 | 0 |
| ATP5F1E | P56381 | 0 | 0 |
| ATP5MC1 | P05496 | 0 | 0 |
| ATP5MD | Q96IX5 | 0 | 0 |
| ATP5ME | P56385 | 0 | 0 |
| ATP5MF | P56134-2 | 0 | 0 |
| ATP5MF | P56134-3 | 0 | 0 |
| ATP5MG | O75964 | 0 | 0 |
| ATP5MPL | P56378 | 0 | 0 |
| ATP5PB | P24539 | 194908.176 | 70766.57 |
| ATP5PD | O75947 | 493614.25 | 1118363.35 |
| ATP5PF | P18859-2 | 0 | 0 |
| ATP5PO | P48047 | 411287.4 | 914029.08 |
| ATP6AP1 | Q15904 | 0 | 0 |
| ATP6AP2 | O75787-2 | 0 | 0 |
| ATP6V0A1 | Q93050-1 | 0 | 0 |
| ATP6V0A2 | Q9Y487 | 0 | 0 |

| Gene | ID | s4_44 | s4_45 |
| --- | --- | --- | --- |
| ATP6V0C | P27449 | 0 | 0 |
| ATP6V0D1 | P61421 | 99684.8 | 0 |
| ATP6V1A | P38606 | 152806.95 | 0 |
| ATP6V1A | P38606-2 | 0 | 0 |
| ATP6V1B1 | P15313 | 0 | 0 |
| ATP6V1B2 | P21281 | 133035.72 | 0 |
| ATP6V1C1 | P21283 | 0 | 0 |
| ATP6V1D | Q9Y5K8 | 0 | 0 |
| ATP6V1E1 | P36543 | 0 | 0 |
| ATP6V1E1 | P36543-2 | 0 | 0 |
| ATP6V1F | Q16864-2 | 0 | 0 |
| ATP6V1G1 | O75348 | 0 | 0 |
| ATP6V1H | Q9UI12-2 | 0 | 0 |
| ATP9A | O75110 | 0 | 0 |
| ATPAF1 | Q5TC12-2 | 0 | 0 |
| ATPAF2 | Q8N5M1 | 0 | 0 |
| ATR | Q13535-2 | 0 | 0 |
| ATRX | P46100-3 | 0 | 0 |
| ATRX | P46100-2 | 0 | 0 |
| ATXN10 | Q9UBB4 | 84207.21 | 0 |
| ATXN10 | Q9UBB4-2 | 0 | 0 |
| ATXN2 | Q99700-2 | 0 | 0 |
| ATXN2L | Q8WWM7-2 | 0 | 0 |
| ATXN7 | O15265-2 | 0 | 0 |
| ATXN7L3B | Q96GX2 | 0 | 0 |
| AUTS2 | Q8WXX7-2 | 0 | 0 |
| AVEN | Q9NQS1 | 0 | 0 |
| AVIL | O75366-2 | 0 | 0 |
| AZGP1 | P25311 | 0 | 0 |
| AZU1 | P20160 | 0 | 0 |
| B2M | P61769 | 0 | 0 |
| B3GALNT1 | O75752 | 0 | 0 |
| B3GALT6 | Q96L58 | 0 | 0 |
| B3GAT3 | O94766-2 | 0 | 0 |
| B3GLCT | Q6Y288 | 305850.12 | 0 |
| B4GALT1 | P15291-2 | 0 | 0 |
| BABAM1 | Q9NWV8 | 0 | 0 |
| BABAM1 | Q9NWV8-3 | 0 | 0 |
| BABAM2 | Q9NXR7 | 0 | 0 |
| BABAM2 | Q9NXR7-1 | 0 | 0 |
| BAG1 | Q99933-3 | 0 | 0 |
| BAG2 | O95816 | 79246.3 | 86422.49 |
| BAG3 | O95817 | 0 | 0 |

| Gene | ID | s4_44 | s4_45 |
|---|---|---|---|
| BAG4 | O95429-2 | 0 | 0 |
| BAG5 | Q9UL15-2 | 90807.97 | 0 |
| BAG6 | P46379-2 | 0 | 0 |
| BAK1 | Q16611 | 0 | 0 |
| BANF1 | O75531 | 719698.94 | 0 |
| BAP18 | Q8IXM2-3 | 0 | 0 |
| BASP1 | P80723 | 0 | 0 |
| BAX | Q07812-2 | 0 | 0 |
| BAZ1B | Q9UIG0-2 | 0 | 0 |
| BBS5 | Q8N3I7 | 0 | 0 |
| BCAM | P50895 | 475196.204 | 192895.36 |
| BCAP31 | P51572-2 | 444546.16 | 117913.64 |
| BCAR1 | P56945-3 | 0 | 0 |
| BCAS2 | O75934 | 0 | 0 |
| BCAS3 | Q9H6U6-2 | 0 | 0 |
| BCAT1 | P54687-5 | 431901.12 | 574897.8 |
| BCAT1 | P54687-2 | 0 | 0 |
| BCAT2 | O15382 | 116312.89 | 0 |
| BCCIP | Q9P287-3 | 283101.34 | 0 |
| BCHE | P06276 | 0 | 0 |
| BCKDHA | P12694 | 0 | 0 |
| BCKDHA | P12694-2 | 0 | 0 |
| BCKDHB | P21953 | 0 | 0 |
| BCKDK | O14874-2 | 0 | 0 |
| BCL11A | Q9H165-6 | 0 | 0 |
| BCL11A | Q9H165 | 0 | 0 |
| BCL11B | Q9C0K0-2 | 0 | 0 |
| BCL2 | P10415-2 | 0 | 0 |
| BCL2L13 | Q9BXK5 | 138494.64 | 45767.47 |
| BCL7C | Q8WUZ0 | 0 | 0 |
| BCL9 | O00512 | 0 | 0 |
| BCL9L | Q86UU0-2 | 0 | 0 |
| BCLAF1 | Q9NYF8-2 | 0 | 0 |
| BCS1L | Q9Y276 | 0 | 0 |
| BDH1 | Q02338 | 0 | 0 |
| BDH2 | Q9BUT1 | 0 | 0 |
| BEND5 | Q7L4P6-2 | 0 | 0 |
| BET1 | O15155 | 0 | 0 |
| BET1L | Q9NYM9 | 0 | 0 |
| BGLAP | P02818 | 0 | 0 |
| BGN | P21810 | 184890.668 | 709454.27 |
| BICD2 | Q8TD16-2 | 0 | 0 |
| BICRA | Q9NZM4-2 | 0 | 0 |

| Gene | ID | s4_44 | s4_45 |
| --- | --- | --- | --- |
| BID | P55957 | 64634.58 | 0 |
| BIN1 | O00499-3 | 4435057.64 | 3312636.2 |
| BIN1 | O00499-10 | 0 | 0 |
| BIRC6 | Q9NR09 | 0 | 0 |
| BLMH | Q13867 | 227415.66 | 0 |
| BLOC1S2 | Q6QNY1-2 | 0 | 0 |
| BLOC1S5 | Q8TDH9-2 | 0 | 0 |
| BLOC1S6 | Q9UL45 | 0 | 0 |
| BLVRA | P53004 | 112389.586 | 0 |
| BLVRB | P30043 | 921936.44 | 1372132.6 |
| BMI1 | P35226 | 0 | 0 |
| BMP2K | Q9NSY1 | 0 | 0 |
| BMS1 | Q14692 | 0 | 0 |
| BNIP1 | Q12981-1 | 0 | 0 |
| BOC | Q9BWV1-2 | 0 | 0 |
| BOD1L1 | Q8NFC6 | 0 | 0 |
| BOLA2 | Q9H3K6 | 0 | 0 |
| BOP1 | Q14137-2 | 0 | 0 |
| BPGM | P07738 | 0 | 0 |
| BPHL | Q86WA6-2 | 0 | 0 |
| BPI | P17213 | 0 | 0 |
| BPNT1 | O95861-2 | 155342.1 | 0 |
| BPNT2 | Q9NX62 | 63440.875 | 0 |
| BPTF | Q12830-2 | 0 | 0 |
| BRAT1 | Q6PJG6 | 0 | 0 |
| BRCC3 | P46736-2 | 0 | 0 |
| BRD3 | Q15059 | 0 | 0 |
| BRD4 | O60885 | 0 | 0 |
| BRD4 | O60885-2 | 0 | 0 |
| BRD7 | Q9NPI1-2 | 0 | 0 |
| BRD9 | Q9H8M2 | 0 | 0 |
| BRF1 | Q92994-3 | 0 | 0 |
| BRF1 | Q92994-2 | 0 | 0 |
| BRI3BP | Q8WY22 | 0 | 0 |
| BRIX1 | Q8TDN6 | 52248.43 | 0 |
| BRMS1 | Q9HCU9 | 0 | 0 |
| BRMS1L | Q5PSV4-2 | 0 | 0 |
| BROX | Q5VW32-2 | 184348.03 | 0 |
| BSCL2 | Q96G97 | 0 | 0 |
| BSG | P35613-2 | 86225.76 | 0 |
| BSN | Q9UPA5 | 0 | 0 |
| BST2 | Q10589-2 | 0 | 0 |
| BTAF1 | O14981 | 0 | 0 |

| Gene | ID | s4_44 | s4_45 |
|---|---|---|---|
| BTD | P43251-2 | 0 | 0 |
| BTF3 | P20290-2 | 554166.194 | 508364.06 |
| BTF3L4 | Q96K17 | 319809.72 | 575025.616 |
| BUB3 | O43684-2 | 234459 | 0 |
| BUD23 | O43709-3 | 0 | 0 |
| BUD31 | P41223-2 | 0 | 0 |
| BYSL | Q13895 | 0 | 0 |
| BZW1 | Q7L1Q6-3 | 0 | 0 |
| BZW2 | Q9Y6E2 | 602955.7 | 0 |
| C11orf54 | Q9H0W9-2 | 155444.77 | 261134.56 |
| C11orf68 | Q9H3H3 | 0 | 0 |
| C11orf95 | C9JLR9 | 0 | 0 |
| C12orf57 | Q99622 | 0 | 0 |
| C17orf75 | Q9HAS0 | 0 | 0 |
| C19orf25 | Q9UFG5-2 | 0 | 81313.2 |
| C1orf174 | Q8IYL3 | 0 | 0 |
| C1QA | P02745 | 0 | 0 |
| C1QB | P02746 | 79504.17 | 0 |
| C1QBP | Q07021 | 703591 | 1050657.38 |
| C1QC | P02747 | 0 | 0 |
| C1QTNF3 | Q9BXJ4-2 | 0 | 0 |
| C1R | P00736 | 116161.34 | 0 |
| C1S | P09871 | 80985.54 | 0 |
| C2 | P06681-3 | 0 | 0 |
| C20orf27 | Q9GZN8-2 | 0 | 0 |
| C2CD5 | Q86YS7-3 | 0 | 0 |
| C2orf49 | Q9BVC5-2 | 0 | 0 |
| C3 | P01024 | 324106.448 | 741048.977 |
| C3orf38 | Q5JPI3-2 | 0 | 0 |
| C4A | P0C0L4 | 226781.98 | 0 |
| C4A | P0C0L4-2 | 0 | 0 |
| C4B | P0C0L5 | 226781.98 | 0 |
| C4BPA | P04003 | 0 | 0 |
| C4BPB | P20851-2 | 0 | 0 |
| C4orf46 | Q504U0 | 0 | 0 |
| C4orf54 | D6RIA3 | 0 | 34803.22 |
| C5 | P01031 | 0 | 0 |
| C5orf24 | Q7Z6I8 | 0 | 0 |
| C5orf24 | Q7Z6I8-2 | 0 | 0 |
| C5orf51 | A6NDU8 | 0 | 0 |
| C6 | P13671 | 0 | 0 |
| C6orf120 | Q7Z4R8 | 0 | 0 |
| C6orf136 | Q5SQH8-2 | 0 | 0 |

| Gene | ID | s4_44 | s4_45 |
| --- | --- | --- | --- |
| C7 | P10643 | 0 | 0 |
| C7orf26 | Q96N11-2 | 0 | 0 |
| C7orf50 | Q9BRJ6 | 0 | 0 |
| C8A | P07357 | 0 | 0 |
| C8B | P07358 | 0 | 0 |
| C8orf33 | Q9H7E9-2 | 0 | 0 |
| C8orf82 | Q6P1X6 | 0 | 0 |
| C9 | P02748 | 0 | 0 |
| C9orf64 | Q5T6V5 | 281990.72 | 0 |
| C9orf78 | Q9NZ63 | 0 | 0 |
| CA1 | P00915 | 892251.4 | 2078112.6 |
| CA2 | P00918 | 2346337.2 | 6611698.23 |
| CA3 | P07451 | 16279796.23 | 26670156.8 |
| CAAP1 | Q9H8G2 | 0 | 0 |
| CAB39 | Q9Y376 | 120315.03 | 231245.84 |
| CAB39L | Q9H9S4 | 0 | 0 |
| CACNA1I | Q9P0X4-2 | 0 | 0 |
| CACNA1S | Q13698 | 49603.37 | 36325.19 |
| CACNA2D1 | P54289-5 | 308614.06 | 0 |
| CACNA2D1 | P54289-2 | 49132.473 | 0 |
| CACNA2D1 | P54289 | 64894.59 | 59372.82 |
| CACNA2D2 | Q9NY47-2 | 0 | 0 |
| CACNB1 | Q02641-2 | 94984.734 | 0 |
| CACNG1 | Q06432 | 0 | 0 |
| CACTIN | Q8WUQ7-2 | 0 | 0 |
| CACYBP | Q9HB71 | 293316.75 | 737037.44 |
| CACYBP | Q9HB71-3 | 0 | 0 |
| CAD | P27708 | 129951.815 | 46991.547 |
| CADM1 | Q9BY67-3 | 437687.4 | 0 |
| CADM1 | Q9BY67-2 | 0 | 0 |
| CADM4 | Q8NFZ8 | 0 | 0 |
| CALCRL | Q16602 | 0 | 0 |
| CALD1 | Q05682 | 178179.95 | 383224.72 |
| CALD1 | Q05682-5 | 178179.95 | 383224.72 |
| CALD1 | Q05682-4 | 0 | 0 |
| CALD1 | Q05682-2 | 0 | 0 |
| CALM1 | P0DP23 | 1978060.54 | 2610523.93 |
| CALML3 | P27482 | 0 | 0 |
| CALML5 | Q9NZT1 | 0 | 0 |
| CALR | P27797 | 2013652.19 | 3562433.48 |
| CALU | O43852-2 | 991969.94 | 500405.2 |
| CALU | O43852-3 | 966307.2 | 500208.1 |
| CAMK1D | Q8IU85 | 0 | 0 |

| Gene | ID | s4_44 | s4_45 |
| --- | --- | --- | --- |
| CAMK2A | Q9UQM7 | 220844.83 | 280610.7 |
| CAMK2A | Q9UQM7-2 | 121792.746 | 82279.665 |
| CAMK2B | Q13554-2 | 71185.5 | 252126.48 |
| CAMK2B | Q13554 | 46605.39 | 37653.06 |
| CAMK2D | Q13557-10 | 711533.44 | 299950.47 |
| CAMK2D | Q13557-3 | 914522.54 | 467485.47 |
| CAMK2D | Q13557-11 | 261181.252 | 167535 |
| CAMK2G | Q13555-10 | 81752.32 | 270180.78 |
| CAMK2G | Q13555-11 | 65750.29 | 67792.53 |
| CAMK4 | Q16566 | 0 | 0 |
| CAMKK2 | Q96RR4-2 | 0 | 0 |
| CAMLG | P49069 | 0 | 0 |
| CAMP | P49913 | 0 | 0 |
| CAND1 | Q86VP6 | 560892.44 | 586451.44 |
| CAND1 | Q86VP6-2 | 0 | 0 |
| CAND2 | O75155 | 138533.11 | 0 |
| CANT1 | Q8WVQ1-3 | 0 | 0 |
| CANX | P27824-2 | 1233865.534 | 1580637.08 |
| CAP1 | Q01518 | 414039.72 | 794750.56 |
| CAP2 | P40123 | 420846.464 | 1040264.8 |
| CAP2 | P40123-2 | 0 | 0 |
| CAPG | P40121 | 212024.17 | 400776.3 |
| CAPN1 | P07384 | 324474.84 | 0 |
| CAPN2 | P17655 | 334315.38 | 0 |
| CAPN2 | P17655-2 | 0 | 0 |
| CAPN3 | P20807 | 382932.62 | 0 |
| CAPN3 | P20807-2 | 0 | 0 |
| CAPN5 | O15484 | 0 | 0 |
| CAPN6 | Q9Y6Q1 | 217673.67 | 119315.24 |
| CAPNS1 | P04632 | 603184 | 538061.2 |
| CAPNS2 | Q96L46 | 0 | 0 |
| CAPRIN1 | Q14444-2 | 273300.223 | 69135.19 |
| CAPZA1 | P52907 | 848512.62 | 2168862.85 |
| CAPZA2 | P47755 | 986997.184 | 2477543.004 |
| CAPZB | P47756 | 179652 | 372827.5 |
| CAPZB | P47756-2 | 179652 | 372827.5 |
| CARD19 | Q96LW7-2 | 0 | 0 |
| CARHSP1 | Q9Y2V2 | 269865.44 | 2177281.8 |
| CARM1 | Q86X55-1 | 417473.2 | 95767.142 |
| CARNS1 | A5YM72-3 | 71837.99 | 0 |
| CARS1 | P49589-2 | 0 | 0 |
| CASD1 | Q96PB1 | 0 | 0 |
| CASK | O14936-3 | 110478.7 | 0 |

| Gene | ID | s4_44 | s4_45 |
| --- | --- | --- | --- |
| CASK | O14936-2 | 0 | 0 |
| CASP1 | P29466-2 | 0 | 0 |
| CASP14 | P31944 | 0 | 0 |
| CASP3 | P42574 | 141113.75 | 0 |
| CASP6 | P55212 | 0 | 0 |
| CASP7 | P55210-3 | 0 | 0 |
| CASQ1 | P31415 | 3267888.2 | 3289676.5 |
| CASQ2 | O14958 | 3459817.33 | 5183025.256 |
| CAST | P20810-2 | 99042.85 | 261177.12 |
| CAST | P20810-6 | 98903.45 | 260809.52 |
| CAST | P20810-10 | 0 | 0 |
| CASTOR2 | A6NHX0 | 61510.61 | 0 |
| CAT | P04040 | 456068.84 | 1119005.6 |
| CATSPERE | Q5SY80-2 | 0 | 0 |
| CAV1 | Q03135 | 280594.59 | 260541.33 |
| CAV2 | P51636-2 | 0 | 0 |
| CAV3 | P56539 | 447278.2 | 63126.492 |
| CAVIN1 | Q6NZI2 | 1275224.86 | 1595781.957 |
| CAVIN2 | O95810 | 300802.608 | 240904.95 |
| CAVIN3 | Q969G5 | 0 | 0 |
| CAVIN4 | Q5BKX8 | 421655.06 | 139438 |
| CBFB | Q13951-2 | 0 | 0 |
| CBLL1 | Q75N03-2 | 0 | 0 |
| CBR1 | P16152 | 198742.67 | 555697.44 |
| CBR3 | O75828 | 0 | 0 |
| CBR4 | Q8N4T8 | 0 | 0 |
| CBSL | P0DN79 | 0 | 0 |
| CBWD6 | Q4V339 | 0 | 0 |
| CBX1 | P83916 | 1068754.066 | 2191164.71 |
| CBX2 | Q14781 | 0 | 0 |
| CBX3 | Q13185 | 969500.186 | 1937024.06 |
| CBX5 | P45973 | 577787.45 | 724733.39 |
| CBX8 | Q9HC52 | 0 | 0 |
| CC2D1A | Q6P1N0-2 | 0 | 0 |
| CC2D1B | Q5T0F9-2 | 0 | 0 |
| CCAR1 | Q8IX12-2 | 40830.516 | 50084.84 |
| CCAR2 | Q8N163 | 79910.33 | 76586.086 |
| CCDC102A | Q96A19 | 0 | 0 |
| CCDC115 | Q96NT0 | 0 | 0 |
| CCDC124 | Q96CT7 | 173971.33 | 0 |
| CCDC127 | Q96BQ5 | 0 | 0 |
| CCDC134 | Q9H6E4 | 0 | 0 |
| CCDC141 | Q6ZP82-2 | 57381.2 | 60800.652 |

| Gene | ID | s4_44 | s4_45 |
| --- | --- | ---: | ---: |
| CCDC167 | Q9P0B6 | 0 | 0 |
| CCDC22 | O60826 | 0 | 0 |
| CCDC25 | Q86WR0 | 0 | 0 |
| CCDC32 | Q9BV29-2 | 0 | 0 |
| CCDC43 | Q96MW1-2 | 0 | 0 |
| CCDC47 | Q96A33-2 | 53702.363 | 56252.652 |
| CCDC50 | Q8IVM0-2 | 0 | 0 |
| CCDC51 | Q96ER9-2 | 0 | 0 |
| CCDC6 | Q16204 | 0 | 0 |
| CCDC8 | Q9H0W5 | 0 | 0 |
| CCDC80 | Q76M96-2 | 0 | 0 |
| CCDC82 | Q8N4S0 | 0 | 0 |
| CCDC88A | Q3V6T2-2 | 0 | 0 |
| CCDC9 | Q9Y3X0 | 0 | 0 |
| CCDC90B | Q9GZT6-2 | 0 | 0 |
| CCDC97 | Q96F63 | 107449.234 | 0 |
| CCKAR | P32238 | 0 | 0 |
| CCM2 | Q9BSQ5-2 | 0 | 0 |
| CCND2 | P30279 | 0 | 0 |
| CCNL1 | Q9UK58-4 | 0 | 0 |
| CCNL1 | Q9UK58-6 | 0 | 0 |
| CCNY | Q8ND76-2 | 0 | 0 |
| CCNYL1 | Q8N7R7-2 | 0 | 0 |
| CCP110 | O43303-2 | 0 | 0 |
| CCS | O14618 | 0 | 0 |
| CCT2 | P78371 | 1240631.06 | 967949.93 |
| CCT3 | P49368 | 787192.82 | 1406219.46 |
| CCT4 | P50991 | 735110.88 | 756987.5 |
| CCT5 | P48643 | 1398503.508 | 737222.256 |
| CCT6A | P40227 | 980735.6 | 943891.358 |
| CCT7 | Q99832 | 578704.6 | 769187.21 |
| CCT8 | P50990 | 612252.6 | 721006.06 |
| CCT8 | P50990-2 | 64353.36 | 0 |
| CD109 | Q6YHK3 | 181437.69 | 0 |
| CD109 | Q6YHK3-2 | 0 | 0 |
| CD14 | P08571 | 0 | 0 |
| CD163 | Q86VB7-2 | 0 | 0 |
| CD200 | P41217-2 | 0 | 0 |
| CD244 | Q9BZW8-2 | 0 | 0 |
| CD248 | Q9HCU0 | 0 | 0 |
| CD276 | Q5ZPR3-4 | 285338.06 | 0 |
| CD276 | Q5ZPR3-3 | 0 | 0 |
| CD2AP | Q9Y5K6 | 0 | 0 |

| Gene | ID | s4_44 | s4_45 |
| --- | --- | --- | --- |
| CD2BP2 | O95400 | 0 | 0 |
| CD34 | P28906 | 0 | 0 |
| CD34 | P28906-2 | 0 | 0 |
| CD36 | P16671 | 521062.03 | 42046.617 |
| CD36 | P16671-3 | 0 | 0 |
| CD44 | P16070-17 | 91631.445 | 0 |
| CD44 | P16070-10 | 0 | 0 |
| CD47 | Q08722-4 | 0 | 0 |
| CD59 | P13987-2 | 0 | 0 |
| CD5L | O43866 | 0 | 0 |
| CD63 | P08962-2 | 0 | 0 |
| CD68 | P34810-2 | 0 | 0 |
| CD81 | P60033 | 616315.1 | 592447.82 |
| CD9 | P21926 | 0 | 0 |
| CD93 | Q9NPY3 | 0 | 0 |
| CD99 | P14209-3 | 0 | 0 |
| CD99L2 | Q8TCZ2-2 | 0 | 0 |
| CDA | P32320 | 0 | 0 |
| CDC16 | Q13042-2 | 0 | 0 |
| CDC23 | Q9UJX2-3 | 0 | 0 |
| CDC27 | P30260-2 | 0 | 0 |
| CDC37 | Q16543 | 0 | 355757.8 |
| CDC40 | O60508 | 0 | 0 |
| CDC42 | P60953 | 465874.6 | 601036 |
| CDC42BPB | Q9Y5S2 | 0 | 0 |
| CDC42EP1 | Q00587-2 | 0 | 0 |
| CDC42EP2 | O14613 | 0 | 0 |
| CDC42EP4 | Q9H3Q1 | 0 | 0 |
| CDC42EP5 | Q6NZY7 | 0 | 0 |
| CDC5L | Q99459 | 220819.945 | 448271.455 |
| CDC73 | Q6P1J9 | 0 | 0 |
| CDH1 | P12830-2 | 0 | 0 |
| CDH11 | P55287 | 0 | 0 |
| CDH11 | P55287-2 | 0 | 0 |
| CDH13 | P55290-4 | 198645.19 | 0 |
| CDH15 | P55291 | 44553.688 | 45480.36 |
| CDH2 | P19022-2 | 0 | 0 |
| CDH5 | P33151-2 | 0 | 0 |
| CDIPT | O14735-3 | 33080.984 | 0 |
| CDK1 | P06493 | 0 | 0 |
| CDK11B | P21127-10 | 0 | 0 |
| CDK13 | Q14004-2 | 0 | 0 |
| CDK2 | P24941-2 | 0 | 0 |

| Gene | ID | s4_44 | s4_45 |
| --- | --- | --- | --- |
| CDK2AP1 | O14519 | 0 | 0 |
| CDK2AP1 | O14519-2 | 0 | 0 |
| CDK5 | Q00535-2 | 0 | 0 |
| CDK5RAP2 | Q96SN8-2 | 0 | 0 |
| CDK5RAP3 | Q96JB5 | 0 | 0 |
| CDK5RAP3 | Q96JB5-2 | 0 | 0 |
| CDK6 | Q00534 | 133191.89 | 0 |
| CDKN1C | P49918-2 | 0 | 0 |
| CDKN2AIP | Q9NXV6 | 0 | 0 |
| CDKN2AIPNL | Q96HQ2 | 0 | 0 |
| CDNF | Q49AH0-2 | 0 | 0 |
| CDON | Q4KMG0-2 | 0 | 0 |
| CDS2 | O95674 | 0 | 0 |
| CDSN | Q15517 | 0 | 0 |
| CDV3 | Q9UKY7-2 | 0 | 0 |
| CDYL | Q9Y232-2 | 0 | 0 |
| CEACAM8 | P31997 | 0 | 0 |
| CEBPZ | Q03701 | 0 | 0 |
| CEFIP | Q711Q0 | 0 | 0 |
| CELF1 | Q92879-4 | 0 | 0 |
| CELF1 | Q92879-2 | 0 | 0 |
| CELF2 | O95319-2 | 0 | 0 |
| CEMIP2 | Q9UHN6-2 | 0 | 0 |
| CENPC | Q03188-2 | 0 | 0 |
| CENPC | Q03188 | 0 | 0 |
| CENPP | Q6IPU0 | 0 | 0 |
| CENPV | Q7Z7K6 | 0 | 0 |
| CENPV | Q7Z7K6-3 | 0 | 0 |
| CEP135 | Q66GS9 | 0 | 0 |
| CEP170 | Q5SW79-2 | 0 | 0 |
| CEP170 | Q5SW79-3 | 0 | 100078.484 |
| CEP192 | Q8TEP8-1 | 0 | 0 |
| CEP250 | Q9BV73 | 0 | 0 |
| CEP41 | Q9BYV8 | 0 | 0 |
| CEP43 | O95684-2 | 0 | 0 |
| CEP97 | Q8IW35-2 | 0 | 33832.89 |
| CEPT1 | Q9Y6K0 | 0 | 0 |
| CERS2 | Q96G23 | 0 | 0 |
| CERS4 | Q9HA82 | 0 | 0 |
| CERS6 | Q6ZMG9-2 | 0 | 0 |
| CERT1 | Q9Y5P4-2 | 0 | 0 |
| CES1 | P23141-2 | 0 | 0 |
| CES2 | O00748-4 | 0 | 0 |

| **Gene** | **ID** | **s4_44** | **s4_45** |
| --- | --- | --- | --- |
| CES4A | Q5XG92-2 | 0 | 0 |
| CETN2 | P41208 | 0 | 0 |
| CFAP20 | Q9Y6A4 | 0 | 0 |
| CFAP298 | P57076 | 0 | 0 |
| CFAP36 | Q96G28-2 | 0 | 0 |
| CFB | P00751 | 0 | 0 |
| CFD | P00746 | 0 | 0 |
| CFDP1 | Q9UEE9 | 0 | 0 |
| CFH | P08603 | 217167.02 | 0 |
| CFHR1 | Q03591 | 0 | 0 |
| CFI | P05156 | 0 | 0 |
| CFL1 | P23528 | 7125712.64 | 5032415.836 |
| CFL2 | Q9Y281 | 7405585.05 | 6243119.8 |
| CFL2 | Q9Y281-3 | 0 | 0 |
| CFP | P27918 | 0 | 0 |
| CGGBP1 | Q9UFW8 | 0 | 0 |
| CHAD | O15335 | 0 | 0 |
| CHADL | Q6NUI6-2 | 0 | 0 |
| CHAF1A | Q13111-3 | 0 | 0 |
| CHAF1A | Q13111 | 0 | 0 |
| CHAF1B | Q13112 | 0 | 0 |
| CHAMP1 | Q96JM3 | 0 | 0 |
| CHCHD10 | Q8WYQ3 | 0 | 0 |
| CHCHD2 | Q9Y6H1 | 0 | 0 |
| CHCHD2P9 | Q5T1J5 | 0 | 0 |
| CHCHD3 | Q9NX63 | 69697.33 | 79049.36 |
| CHCHD6 | Q9BRQ6 | 0 | 0 |
| CHD3 | Q12873-2 | 170923.031 | 50092.016 |
| CHD4 | Q14839-2 | 173174.376 | 50900.402 |
| CHD8 | Q9HCK8-2 | 0 | 0 |
| CHDH | Q8NE62 | 0 | 0 |
| CHERP | Q8IWX8 | 0 | 0 |
| CHID1 | Q9BWS9-2 | 0 | 0 |
| CHIT1 | Q13231-2 | 0 | 0 |
| CHKB | Q9Y259 | 0 | 0 |
| CHMP2A | O43633 | 0 | 0 |
| CHMP2B | Q9UQN3-2 | 0 | 0 |
| CHMP3 | Q9Y3E7-2 | 0 | 0 |
| CHMP4A | Q9BY43-2 | 0 | 0 |
| CHMP4B | Q9H444 | 185541.4 | 0 |
| CHMP5 | Q9NZZ3 | 140891.34 | 0 |
| CHMP6 | Q96FZ7 | 0 | 0 |
| CHMP7 | Q8WUX9 | 0 | 0 |

| Gene | ID | s4_44 | s4_45 |
| --- | --- | --- | --- |
| CHN1 | P15882-3 | 0 | 0 |
| CHORDC1 | Q9UHD1 | 167015.17 | 0 |
| CHP1 | Q99653 | 144516.22 | 0 |
| CHRAC1 | Q9NRG0 | 0 | 0 |
| CHST14 | Q8NCH0 | 0 | 0 |
| CHST3 | Q7LGC8 | 0 | 0 |
| CHST9 | Q7L1S5 | 0 | 0 |
| CHSY1 | Q86X52 | 0 | 0 |
| CHTOP | Q9Y3Y2-3 | 124755.922 | 83471.5 |
| CIAO1 | O76071 | 0 | 0 |
| CIAO2A | Q9H5X1 | 0 | 0 |
| CIAO2B | Q9Y3D0 | 0 | 0 |
| CIAO3 | Q9H6Q4-3 | 0 | 0 |
| CIAPIN1 | Q6FI81-3 | 116445.59 | 0 |
| CIC | Q96RK0 | 0 | 0 |
| CILP | O75339 | 0 | 0 |
| CILP2 | Q8IUL8 | 0 | 0 |
| CIRBP | Q14011 | 1012399.56 | 1317132.9 |
| CIRBP | Q14011-2 | 0 | 0 |
| CISD1 | Q9NZ45 | 0 | 0 |
| CISD2 | Q8N5K1 | 0 | 0 |
| CIZ1 | Q9ULV3-5 | 0 | 0 |
| CKAP4 | Q07065 | 712873.07 | 1345628.3 |
| CKAP5 | Q14008-2 | 90156.96 | 0 |
| CKB | P12277 | 64613704.6 | 79018439.16 |
| CKM | P06732 | 30776838.94 | 42062008.95 |
| CKMT1A | P12532-2 | 0 | 495729.84 |
| CKMT2 | P17540 | 508006.16 | 720761.56 |
| CLASP1 | Q7Z460 | 210215.19 | 0 |
| CLASP1 | Q7Z460-5 | 0 | 0 |
| CLASP2 | O75122 | 142359.44 | 0 |
| CLASP2 | O75122-3 | 187930.69 | 0 |
| CLC | Q05315 | 0 | 0 |
| CLCC1 | Q96S66-2 | 0 | 0 |
| CLCN5 | P51795-2 | 0 | 0 |
| CLCN6 | P51797-5 | 0 | 0 |
| CLDND1 | Q9NY35-2 | 0 | 0 |
| CLEC3B | P05452 | 0 | 268505.34 |
| CLGN | O14967 | 0 | 0 |
| CLIC1 | O00299 | 956498.25 | 1077915.1 |
| CLIC3 | O95833 | 0 | 0 |
| CLIC4 | Q9Y696 | 535802.06 | 414130.06 |
| CLIC5 | Q9NZA1-2 | 110766.164 | 0 |

| Gene | ID | s4_44 | s4_45 |
| --- | --- | --- | --- |
| CLINT1 | Q14677-3 | 0 | 0 |
| CLIP1 | P30622-1 | 0 | 0 |
| CLIP2 | Q9UDT6-2 | 0 | 0 |
| CLMP | Q9H6B4 | 0 | 0 |
| CLN6 | Q9NWW5 | 0 | 0 |
| CLNS1A | P54105 | 111444.44 | 0 |
| CLPB | Q9H078-2 | 0 | 0 |
| CLPP | Q16740 | 0 | 0 |
| CLPTM1 | O96005-3 | 0 | 0 |
| CLPTM1L | Q96KA5-2 | 33383.734 | 38644.895 |
| CLPX | O76031 | 0 | 0 |
| CLSTN1 | O94985-2 | 0 | 0 |
| CLTA | P09496-3 | 0 | 0 |
| CLTB | P09497-2 | 0 | 0 |
| CLTC | Q00610-2 | 996822.47 | 756855.09 |
| CLU | P10909-2 | 241418.346 | 493626.325 |
| CLUH | O75153 | 0 | 0 |
| CLYBL | Q8N0X4 | 0 | 0 |
| CMA1 | P23946 | 0 | 0 |
| CMAS | Q8NFW8 | 0 | 0 |
| CMBL | Q96DG6 | 152304.44 | 0 |
| CMC1 | Q7Z7K0 | 0 | 0 |
| CMPK1 | P30085-3 | 415327.03 | 0 |
| CMSS1 | Q9BQ75-2 | 0 | 0 |
| CMTR1 | Q8N1G2 | 0 | 0 |
| CMYA5 | Q8N3K9 | 0 | 42599.277 |
| CNBP | P62633-2 | 0 | 349513.1 |
| CNBP | P62633-4 | 0 | 359095.84 |
| CNDP2 | Q96KP4 | 806703.94 | 585241.94 |
| CNDP2 | Q96KP4-2 | 0 | 0 |
| CNIH1 | O95406 | 0 | 0 |
| CNIH4 | Q9P003 | 0 | 0 |
| CNMD | O75829-2 | 0 | 0 |
| CNN1 | P51911 | 0 | 0 |
| CNN1 | P51911-2 | 0 | 0 |
| CNN2 | Q99439 | 66528.18 | 0 |
| CNN3 | Q15417 | 645792.83 | 657292.41 |
| CNNM3 | Q8NE01-2 | 0 | 0 |
| CNOT1 | A5YKK6 | 0 | 0 |
| CNOT1 | A5YKK6-2 | 0 | 0 |
| CNOT10 | Q9H9A5-2 | 0 | 0 |
| CNOT11 | Q9UKZ1 | 0 | 0 |
| CNOT2 | Q9NZN8-5 | 0 | 0 |

| Gene | ID | s4_44 | s4_45 |
| --- | --- | --- | --- |
| CNOT2 | Q9NZN8-4 | 0 | 0 |
| CNOT3 | O75175 | 0 | 0 |
| CNOT4 | O95628-10 | 0 | 0 |
| CNOT7 | Q9UIV1-2 | 0 | 0 |
| CNOT9 | Q92600-2 | 0 | 0 |
| CNP | P09543-2 | 0 | 0 |
| CNPY2 | Q9Y2B0 | 218561.9 | 0 |
| CNPY3 | Q9BT09 | 0 | 0 |
| CNPY4 | Q8N129 | 0 | 0 |
| CNRIP1 | Q96F85-2 | 0 | 0 |
| CNTFR | P26992 | 94823.47 | 0 |
| CNTN1 | Q12860-2 | 0 | 0 |
| CNTN2 | Q02246 | 0 | 0 |
| CNTNAP1 | P78357 | 0 | 0 |
| COA3 | Q9Y2R0 | 0 | 0 |
| COASY | Q13057-2 | 0 | 0 |
| COBL | O75128-2 | 415345.07 | 70475.37 |
| COG1 | Q8WTW3 | 0 | 0 |
| COG2 | Q14746-2 | 0 | 0 |
| COG3 | Q96JB2-2 | 0 | 0 |
| COG3 | Q96JB2 | 0 | 0 |
| COG4 | Q9H9E3 | 0 | 0 |
| COG5 | Q9UP83-2 | 0 | 0 |
| COG6 | Q9Y2V7-2 | 0 | 0 |
| COG8 | Q96MW5 | 0 | 0 |
| COIL | P38432 | 0 | 0 |
| COL11A1 | P12107-2 | 0 | 0 |
| COL11A1 | P12107-3 | 0 | 132977.94 |
| COL11A2 | P13942-2 | 0 | 75596.85 |
| COL11A2 | P13942-8 | 0 | 0 |
| COL12A1 | Q99715 | 984435.3 | 1666293.44 |
| COL14A1 | Q05707-2 | 305197.5 | 720896.94 |
| COL14A1 | Q05707 | 335726.655 | 496943.11 |
| COL15A1 | P39059 | 271073.783 | 137555.19 |
| COL16A1 | Q07092-2 | 0 | 0 |
| COL16A1 | Q07092 | 0 | 0 |
| COL18A1 | P39060-1 | 197346.02 | 226253.95 |
| COL19A1 | Q14993 | 0 | 0 |
| COL1A1 | P02452 | 1595538.9 | 1679211.81 |
| COL1A2 | P08123 | 3660610.15 | 4067737.66 |
| COL21A1 | Q96P44-3 | 326608.75 | 266650.62 |
| COL22A1 | Q8NFW1-2 | 0 | 68450.16 |
| COL26A1 | Q96A83-2 | 0 | 0 |

| Gene | ID | s4_44 | s4_45 |
| --- | --- | ---: | ---: |
| COL27A1 | Q8IZC6 | 0 | 0 |
| COL2A1 | P02458 | 0 | 146996.766 |
| COL3A1 | P02461 | 693044.84 | 990741.84 |
| COL4A1 | P02462 | 256650.67 | 305200.81 |
| COL4A2 | P08572 | 362529.91 | 258381.215 |
| COL4A6 | Q14031-2 | 0 | 0 |
| COL5A1 | P20908 | 600756.986 | 515207.47 |
| COL5A2 | P05997 | 296920.33 | 226922.76 |
| COL5A3 | P25940 | 253432.195 | 79571.01 |
| COL6A1 | P12109 | 1134748.6 | 1321144.09 |
| COL6A2 | P12110 | 882845.31 | 707222.49 |
| COL6A2 | P12110-2 | 568098.75 | 671506.06 |
| COL6A3 | P12111-2 | 203598.62 | 245005 |
| COL6A3 | P12111 | 1055624.28 | 1163585.33 |
| COL6A6 | A6NMZ7 | 1245613.07 | 940911.57 |
| COL7A1 | Q02388-2 | 0 | 0 |
| COL8A2 | P25067 | 0 | 0 |
| COL9A1 | P20849 | 0 | 0 |
| COL9A2 | Q14055 | 0 | 0 |
| COL9A3 | Q14050 | 0 | 0 |
| COLEC12 | Q5KU26 | 0 | 0 |
| COLGALT1 | Q8NBJ5 | 46835.03 | 0 |
| COLGALT2 | Q8IYK4 | 0 | 0 |
| COMMD1 | Q8N668 | 0 | 0 |
| COMMD10 | Q9Y6G5 | 0 | 0 |
| COMMD2 | Q86X83-2 | 128453.8 | 0 |
| COMMD3 | Q9UBI1 | 0 | 209136.11 |
| COMMD4 | Q9H0A8 | 0 | 0 |
| COMMD6 | Q7Z4G1-2 | 0 | 0 |
| COMMD7 | Q86VX2-2 | 0 | 0 |
| COMMD8 | Q9NX08 | 0 | 0 |
| COMMD9 | Q9P000 | 126111.84 | 0 |
| COMP | P49747 | 99484.29 | 431147.345 |
| COMP | P49747-2 | 0 | 0 |
| COMT | P21964-2 | 821022.347 | 61217.66 |
| COPA | P53621-2 | 481536.752 | 578082.08 |
| COPB1 | P53618 | 456095.557 | 351614.01 |
| COPB2 | P35606 | 709215.1 | 574275.87 |
| COPB2 | P35606-2 | 0 | 0 |
| COPE | O14579 | 105069.07 | 501239.44 |
| COPE | O14579-2 | 0 | 0 |
| COPG1 | Q9Y678 | 421802.7 | 678534.889 |
| COPG2 | Q9UBF2 | 374707.28 | 632273.94 |

| Gene | ID | s4_44 | s4_45 |
| --- | --- | --- | --- |
| COPG2 | Q9UBF2-2 | 0 | 0 |
| COPS2 | P61201-2 | 360373.22 | 0 |
| COPS3 | Q9UNS2 | 267550 | 526763.2 |
| COPS4 | Q9BT78 | 318297.62 | 390544.84 |
| COPS4 | Q9BT78-2 | 0 | 0 |
| COPS5 | Q92905 | 136683.52 | 0 |
| COPS6 | Q7L5N1 | 155122.66 | 0 |
| COPS7A | Q9UBW8 | 196596.5 | 0 |
| COPS7B | Q9H9Q2 | 73086.45 | 0 |
| COPS8 | Q99627 | 204302.22 | 0 |
| COPZ1 | P61923 | 184290.66 | 245263.86 |
| COPZ1 | P61923-4 | 0 | 0 |
| COPZ2 | Q9P299 | 0 | 0 |
| COQ10A | Q96MF6-2 | 0 | 0 |
| COQ3 | Q9NZJ6 | 0 | 0 |
| COQ5 | Q5HYK3 | 146052.55 | 0 |
| COQ6 | Q9Y2Z9-3 | 0 | 0 |
| COQ7 | Q99807-2 | 0 | 0 |
| COQ8A | Q8NI60 | 0 | 0 |
| COQ9 | O75208 | 139956.53 | 0 |
| CORO1A | P31146 | 142152.16 | 0 |
| CORO1B | Q9BR76 | 145495.39 | 576629.4 |
| CORO1C | Q9ULV4-2 | 732945.44 | 602221.65 |
| CORO6 | Q6QEF8-3 | 177707.28 | 0 |
| CORO6 | Q6QEF8-5 | 0 | 0 |
| CORO7 | P57737-3 | 236099.38 | 82405.31 |
| COTL1 | Q14019 | 266399.62 | 0 |
| COX11 | Q9Y6N1 | 0 | 0 |
| COX11 | Q9Y6N1-2 | 0 | 0 |
| COX17 | Q14061 | 0 | 0 |
| COX20 | Q5RI15-2 | 0 | 0 |
| COX4I1 | P13073 | 0 | 0 |
| COX5A | P20674 | 128472.414 | 170769.23 |
| COX5B | P10606 | 237935.67 | 243170.36 |
| COX6A1 | P12074 | 0 | 0 |
| COX6A2 | Q02221 | 0 | 0 |
| COX6B1 | P14854 | 74200.22 | 81245.97 |
| COX6C | P09669 | 0 | 0 |
| COX7A1 | P24310 | 0 | 0 |
| COX7A2 | P14406 | 0 | 0 |
| COX7A2L | O14548 | 54941.4 | 77470.16 |
| COX7C | P15954 | 0 | 0 |
| CP | P00450 | 0 | 0 |

| Gene | ID | s4_44 | s4_45 |
| --- | --- | --- | --- |
| CPA3 | P15088 | 0 | 0 |
| CPE | P16870-2 | 0 | 0 |
| CPEB3 | Q8NE35-2 | 0 | 0 |
| CPM | P14384 | 0 | 0 |
| CPN1 | P15169 | 0 | 0 |
| CPN2 | P22792 | 0 | 0 |
| CPNE1 | Q99829 | 274127.06 | 585069.2 |
| CPNE2 | Q96FN4 | 0 | 0 |
| CPNE2 | Q96FN4-2 | 0 | 0 |
| CPNE3 | O75131 | 272505.06 | 315150.72 |
| CPNE8 | Q86YQ8 | 0 | 0 |
| CPOX | P36551 | 0 | 0 |
| CPPED1 | Q9BRF8 | 124102.73 | 0 |
| CPQ | Q9Y646 | 187163.84 | 0 |
| CPSF1 | Q10570 | 0 | 0 |
| CPSF2 | Q9P2I0 | 0 | 0 |
| CPSF3 | Q9UKF6 | 0 | 0 |
| CPSF4 | O95639-2 | 0 | 0 |
| CPSF6 | Q16630-2 | 134237.55 | 55745.473 |
| CPSF7 | Q8N684-2 | 56212 | 41650.793 |
| CPT1A | P50416-2 | 0 | 0 |
| CPT1B | Q92523 | 0 | 0 |
| CPT2 | P23786 | 0 | 0 |
| CPXM1 | Q96SM3 | 0 | 0 |
| CPXM2 | Q8N436 | 0 | 0 |
| CRABP1 | P29762 | 0 | 0 |
| CRABP2 | P29373 | 446531.03 | 0 |
| CRACD | Q6ZU35 | 0 | 0 |
| CRADD | P78560 | 0 | 0 |
| CRAT | P43155-2 | 156585.58 | 0 |
| CRAT | P43155-3 | 0 | 0 |
| CRBN | Q96SW2-2 | 0 | 0 |
| CREB1 | P16220 | 0 | 0 |
| CREB1 | P16220-2 | 0 | 0 |
| CREB5 | Q02930-2 | 0 | 0 |
| CREBBP | Q92793 | 0 | 0 |
| CREBBP | Q92793-2 | 0 | 0 |
| CREG1 | O75629 | 0 | 0 |
| CRELD1 | Q96HD1-2 | 0 | 0 |
| CRELD1 | Q96HD1 | 0 | 0 |
| CRELD2 | Q6UXH1-4 | 0 | 0 |
| CRIP1 | P50238 | 0 | 0 |
| CRIP2 | P52943-2 | 1563322.9 | 1500892.6 |

| Gene | ID | s4_44 | s4_45 |
| --- | --- | --- | --- |
| CRK | P46108 | 186203.19 | 322584.8 |
| CRKL | P46109 | 379321.7 | 373810.474 |
| CRMP1 | Q14194-2 | 134409.67 | 0 |
| CRNKL1 | Q9BZJ0-2 | 0 | 0 |
| CRNN | Q9UBG3 | 0 | 0 |
| CROCC | Q5TZA2 | 58133.53 | 61527.523 |
| CROCC | Q5TZA2-2 | 0 | 0 |
| CRTAP | O75718 | 0 | 90418.83 |
| CRTC3 | Q6UUV7-3 | 0 | 0 |
| CRYAB | P02511 | 7783803.43 | 3040355.84 |
| CRYBG1 | Q9Y4K1 | 0 | 0 |
| CRYBG3 | Q68DQ2 | 0 | 0 |
| CRYL1 | Q9Y2S2 | 174564.42 | 0 |
| CRYM | Q14894 | 0 | 0 |
| CRYZ | Q08257 | 585228.06 | 603366.06 |
| CRYZ | Q08257-3 | 0 | 0 |
| CRYZL1 | O95825 | 0 | 0 |
| CS | O75390 | 342607 | 462899.56 |
| CSDE1 | O75534-4 | 773598.5 | 0 |
| CSDE1 | O75534-2 | 49296.582 | 46764.11 |
| CSE1L | P55060-3 | 437113.84 | 364380.66 |
| CSGALNACT2 | Q8N6G5-2 | 0 | 0 |
| CSK | P41240 | 107922.945 | 0 |
| CSN1S1 | P02662 | 0 | 0 |
| CSN1S2 | P02663 | 0 | 0 |
| CSN2 | P02666 | 0 | 0 |
| CSN3 | P02668 | 0 | 0 |
| CSNK1A1 | P48729-3 | 0 | 0 |
| CSNK1D | P48730-2 | 0 | 0 |
| CSNK2A1 | P68400 | 251282.2 | 457052.16 |
| CSNK2A2 | P19784 | 169043.62 | 0 |
| CSNK2B | P67870 | 172796.61 | 336865.28 |
| CSPG4 | Q6UVK1 | 398309.94 | 433529.14 |
| CSRP1 | P21291 | 97075.586 | 0 |
| CSRP2 | Q16527 | 0 | 0 |
| CSRP3 | P50461 | 731889.906 | 1392309.533 |
| CST3 | P01034 | 0 | 0 |
| CST6 | Q15828 | 0 | 0 |
| CSTB | P04080 | 84106.336 | 337598.75 |
| CSTF1 | Q05048 | 41095.688 | 40170.387 |
| CSTF2 | P33240-2 | 0 | 0 |
| CSTF2T | Q9H0L4 | 0 | 0 |
| CSTF3 | Q12996 | 44183.496 | 35014.11 |

| Gene | ID | s4_44 | s4_45 |
|---|---|---:|---:|
| CTBP1 | Q13363-2 | 196876.86 | 76955.75 |
| CTBP2 | P56545-2 | 58303.395 | 61032.59 |
| CTCF | P49711 | 0 | 0 |
| CTDNEP1 | O95476 | 0 | 0 |
| CTDP1 | Q9Y5B0-4 | 0 | 0 |
| CTDSP1 | Q9GZU7-2 | 0 | 0 |
| CTDSPL | O15194-2 | 0 | 0 |
| CTDSPL2 | Q05D32-2 | 0 | 0 |
| CTHRC1 | Q96CG8 | 0 | 0 |
| CTIF | O43310-2 | 0 | 0 |
| CTNNA1 | P35221 | 283374.51 | 619314.46 |
| CTNNA1 | P35221-2 | 43498.555 | 42664.664 |
| CTNNA2 | P26232-2 | 413819.05 | 139580.08 |
| CTNNB1 | P35222 | 296780.425 | 124234.18 |
| CTNNBL1 | Q8WYA6-4 | 0 | 0 |
| CTNND1 | O60716-2 | 76174.9 | 81676.74 |
| CTNND1 | O60716-10 | 0 | 0 |
| CTPS1 | P17812 | 0 | 0 |
| CTPS2 | Q9NRF8 | 0 | 0 |
| CTR9 | Q6PD62 | 0 | 0 |
| CTSA | P10619-2 | 0 | 0 |
| CTSB | P07858 | 0 | 0 |
| CTSC | P53634 | 128840.47 | 0 |
| CTSD | P07339 | 496079.12 | 460523 |
| CTSG | P08311 | 0 | 0 |
| CTSH | P09668 | 0 | 0 |
| CTSK | P43235 | 0 | 0 |
| CTSL | P07711 | 0 | 0 |
| CTSS | P25774-2 | 0 | 0 |
| CTSV | O60911 | 0 | 0 |
| CTSZ | Q9UBR2 | 301809.75 | 0 |
| CTTN | Q14247 | 0 | 0 |
| CUL1 | Q13616 | 179236.95 | 0 |
| CUL2 | Q13617-2 | 153175.75 | 0 |
| CUL3 | Q13618-2 | 133820.75 | 0 |
| CUL4A | Q13619 | 109660.75 | 0 |
| CUL4A | Q13619-2 | 0 | 0 |
| CUL4B | Q13620-1 | 0 | 0 |
| CUL5 | Q93034 | 98562.414 | 0 |
| CUL7 | Q14999-2 | 0 | 0 |
| CUSTOS | Q96C57 | 0 | 0 |
| CUTA | O60888-2 | 275251.12 | 0 |
| CUTC | Q9NTM9 | 0 | 0 |

| Gene | ID | s4_44 | s4_45 |
| --- | --- | --- | --- |
| CUX1 | P39880-2 | 0 | 0 |
| CUX1 | Q13948-10 | 0 | 0 |
| CUX2 | O14529 | 0 | 0 |
| CWC15 | Q9P013 | 0 | 0 |
| CWC27 | Q6UX04 | 92865.09 | 0 |
| CWF19L1 | Q69YN2 | 0 | 0 |
| CXorf56 | Q9H5V9-2 | 0 | 0 |
| CXXC1 | Q9P0U4-2 | 0 | 0 |
| CYB5A | P00167 | 0 | 0 |
| CYB5B | O43169 | 271007.34 | 54524.297 |
| CYB5R1 | Q9UHQ9 | 297262.47 | 135640.865 |
| CYB5R2 | Q6BCY4 | 0 | 0 |
| CYB5R2 | Q6BCY4-2 | 0 | 51645.95 |
| CYB5R3 | P00387-2 | 470196.573 | 527527.41 |
| CYBB | P04839 | 0 | 0 |
| CYBC1 | Q9BQA9-2 | 0 | 0 |
| CYC1 | P08574 | 356885.405 | 150656.1 |
| CYCS | P99999 | 367281.53 | 0 |
| CYFIP1 | Q7L576 | 113716.414 | 0 |
| CYGB | Q8WWM9 | 66935.74 | 0 |
| CYP20A1 | Q6UW02-2 | 0 | 0 |
| CYP2G1P | Q6ZSU1 | 0 | 0 |
| CYP51A1 | Q16850-2 | 0 | 0 |
| CYP7B1 | O75881 | 0 | 0 |
| CYRIB | Q9NUQ9 | 191929.23 | 372373.6 |
| CYTH2 | Q99418-2 | 0 | 0 |
| CYTL1 | Q9NRR1 | 0 | 0 |
| CZIB | Q9NWV4 | 0 | 928044.6 |
| D2HGDH | Q8N465-2 | 0 | 0 |
| DAB2 | P98082 | 0 | 0 |
| DAB2 | P98082-3 | 67219.33 | 70423.56 |
| DACH1 | Q9UI36-2 | 0 | 0 |
| DAD1 | P61803 | 0 | 0 |
| DAG1 | Q14118 | 241321.11 | 0 |
| DAP3 | P51398-2 | 0 | 0 |
| DAPK2 | Q9UIK4-2 | 0 | 0 |
| DARS1 | P14868 | 262492.88 | 530533.9 |
| DARS1 | P14868-2 | 0 | 0 |
| DARS2 | Q6PI48 | 0 | 0 |
| DAXX | Q9UER7-2 | 0 | 0 |
| DAXX | Q9UER7 | 0 | 0 |
| DAZAP1 | Q96EP5-2 | 120102.984 | 63369.293 |
| DBI | P07108-2 | 0 | 356246.38 |

| Gene | ID | s4_44 | s4_45 |
| --- | --- | --- | --- |
| DBN1 | Q16643 | 1939419.5 | 2558679 |
| DBN1 | Q16643-3 | 81555.89 | 90773.99 |
| DBNL | Q9UJU6-2 | 127045.69 | 0 |
| DBNL | Q9UJU6 | 0 | 0 |
| DBR1 | Q9UK59 | 0 | 0 |
| DBT | P11182 | 115389.53 | 0 |
| DCAF11 | Q8TEB1 | 0 | 0 |
| DCAF6 | Q58WW2-2 | 0 | 0 |
| DCAF7 | P61962 | 92309.5 | 119961.76 |
| DCAF8 | Q5TAQ9 | 0 | 0 |
| DCAKD | Q8WVC6 | 0 | 0 |
| DCAKD | Q8WVC6-2 | 0 | 0 |
| DCD | P81605 | 0 | 0 |
| DCDC2B | A2VCK2 | 0 | 0 |
| DCHS1 | Q96JQ0 | 458422.1 | 0 |
| DCK | P27707 | 0 | 0 |
| DCLK1 | O15075-2 | 419097.845 | 80809.87 |
| DCN | P07585 | 1025013.666 | 755654.4 |
| DCP1A | Q9NPI6-2 | 0 | 0 |
| DCP1A | Q9NPI6 | 36998.805 | 47136.98 |
| DCP1B | Q8IZD4 | 0 | 37222.11 |
| DCPS | Q96C86 | 651950.5 | 0 |
| DCTD | P32321-2 | 0 | 0 |
| DCTN1 | Q14203-3 | 277253.03 | 407515.53 |
| DCTN2 | Q13561 | 356645.8 | 1114101.6 |
| DCTN2 | Q13561-2 | 73742.016 | 52372.547 |
| DCTN3 | O75935-3 | 0 | 0 |
| DCTN4 | Q9UJW0-3 | 171781.02 | 0 |
| DCTN4 | Q9UJW0-2 | 0 | 0 |
| DCTN5 | Q9BTE1-2 | 0 | 0 |
| DCTN6 | O00399 | 109018.9 | 0 |
| DCTPP1 | Q9H773 | 0 | 0 |
| DCUN1D1 | Q96GG9 | 231232.27 | 0 |
| DCX | O43602-2 | 120226.25 | 0 |
| DCXR | Q7Z4W1 | 0 | 0 |
| DDAH1 | O94760 | 484564.03 | 0 |
| DDAH2 | O95865 | 1356000.4 | 2107716.8 |
| DDB1 | Q16531 | 217815.273 | 433663.1 |
| DDI2 | Q5TDH0-3 | 156325.05 | 0 |
| DDO | Q99489-3 | 0 | 0 |
| DDOST | P39656 | 441408.03 | 489691.17 |
| DDRGK1 | Q96HY6 | 245152.647 | 48405.836 |
| DDT | P30046 | 249984.92 | 0 |

| Gene | ID | s4_44 | s4_45 |
| --- | --- | --- | --- |
| DDX1 | Q92499 | 607128.372 | 453874.547 |
| DDX10 | Q13206 | 0 | 0 |
| DDX17 | Q92841 | 355440.824 | 1020710.27 |
| DDX18 | Q9NVP1 | 107799.945 | 0 |
| DDX19A | Q9NUU7 | 210425.94 | 0 |
| DDX19B | Q9UMR2 | 209704.9 | 0 |
| DDX20 | Q9UHI6 | 0 | 0 |
| DDX21 | Q9NR30-2 | 146024.95 | 0 |
| DDX23 | Q9BUQ8 | 0 | 0 |
| DDX24 | Q9GZR7-2 | 0 | 0 |
| DDX27 | Q96GQ7 | 0 | 0 |
| DDX31 | Q9H8H2 | 0 | 0 |
| DDX31 | Q9H8H2-2 | 0 | 0 |
| DDX39A | O00148 | 566257.8 | 758229.6 |
| DDX39B | Q13838-2 | 689389.06 | 798220.94 |
| DDX3X | O00571 | 318147.3 | 583595.6 |
| DDX3Y | O15523 | 292210.354 | 462459.23 |
| DDX41 | Q9UJV9 | 0 | 0 |
| DDX42 | Q86XP3 | 156432.3 | 0 |
| DDX42 | Q86XP3-2 | 0 | 0 |
| DDX46 | Q7L014 | 81911.22 | 0 |
| DDX47 | Q9H0S4-2 | 0 | 0 |
| DDX5 | P17844 | 283961.15 | 69561.31 |
| DDX50 | Q9BQ39 | 0 | 0 |
| DDX52 | Q9Y2R4 | 0 | 0 |
| DDX54 | Q8TDD1-2 | 0 | 0 |
| DDX56 | Q9NY93-2 | 0 | 0 |
| DDX6 | P26196 | 203803.072 | 0 |
| DECR1 | Q16698-2 | 304705.9 | 685189.2 |
| DEFA1 | P59665 | 0 | 0 |
| DEFA4 | P12838 | 0 | 0 |
| DEGS1 | O15121 | 0 | 0 |
| DEK | P35659 | 0 | 0 |
| DENND10 | Q8TCE6 | 0 | 0 |
| DENND2A | Q9ULE3-2 | 0 | 0 |
| DENND4C | Q5VZ89-3 | 0 | 0 |
| DENR | O43583 | 378968.47 | 259190.69 |
| DEPDC5 | O75140-1 | 0 | 0 |
| DEPTOR | Q8TB45 | 0 | 0 |
| DERA | Q9Y315 | 118021.08 | 0 |
| DERL1 | Q9BUN8-2 | 0 | 0 |
| DERL2 | Q9GZP9 | 0 | 0 |
| DES | P17661 | 5712734.14 | 5476102.96 |

| Gene | ID | s4_44 | s4_45 |
| --- | --- | --- | --- |
| DESI2 | Q9BSY9 | 0 | 0 |
| DFFA | O00273 | 0 | 0 |
| DFFB | O76075-2 | 0 | 0 |
| DGAT1 | O75907 | 0 | 0 |
| DGKA | P23743 | 0 | 0 |
| DGLUCY | Q7Z3D6-2 | 115951.27 | 0 |
| DGUOK | Q16854-2 | 0 | 0 |
| DHCR24 | Q15392-2 | 0 | 0 |
| DHCR7 | Q9UBM7 | 0 | 0 |
| DHFR | P00374-2 | 0 | 0 |
| DHPS | P49366-2 | 0 | 0 |
| DHRS1 | Q96LJ7 | 0 | 0 |
| DHRS11 | Q6UWP2 | 0 | 0 |
| DHRS4L2 | Q6PKH6-2 | 0 | 0 |
| DHRS7 | Q9Y394-2 | 479763.102 | 0 |
| DHRS7B | Q6IAN0 | 0 | 0 |
| DHRS7C | A6NNS2-2 | 172402.75 | 0 |
| DHTKD1 | Q96HY7 | 0 | 0 |
| DHX15 | O43143 | 411473.348 | 60250.617 |
| DHX16 | O60231 | 31289.943 | 0 |
| DHX29 | Q7Z478 | 0 | 0 |
| DHX30 | Q7L2E3-2 | 0 | 0 |
| DHX36 | Q9H2U1-3 | 0 | 0 |
| DHX38 | Q92620 | 0 | 0 |
| DHX40 | Q8IX18-2 | 0 | 0 |
| DHX57 | Q6P158 | 0 | 0 |
| DHX8 | Q14562 | 0 | 0 |
| DHX9 | Q08211 | 591220.8 | 580296.9 |
| DIABLO | Q9NR28-2 | 0 | 0 |
| DIAPH1 | O60610-2 | 0 | 0 |
| DIAPH3 | Q9NSV4-2 | 0 | 0 |
| DICER1 | Q9UPY3 | 0 | 0 |
| DIDO1 | Q9BTC0 | 0 | 0 |
| DIMT1 | Q9UNQ2 | 0 | 0 |
| DIP2A | Q14689-5 | 0 | 0 |
| DIP2B | Q9P265 | 0 | 0 |
| DIP2C | Q9Y2E4 | 0 | 0 |
| DIS3 | Q9Y2L1 | 0 | 0 |
| DIS3 | Q9Y2L1-2 | 0 | 0 |
| DIS3L2 | Q8IYB7-2 | 0 | 0 |
| DKC1 | O60832 | 85468.305 | 0 |
| DKC1 | O60832-2 | 0 | 0 |
| DLAT | P10515 | 448109.48 | 85776.734 |

| Gene | ID | s4_44 | s4_45 |
| --- | --- | --- | --- |
| DLD | P09622 | 752427.3 | 1038337.6 |
| DLD | P09622-3 | 34994.43 | 0 |
| DLD | P09622-2 | 0 | 0 |
| DLG1 | Q12959-2 | 110511.8 | 0 |
| DLG1 | Q12959-3 | 110511.8 | 0 |
| DLG3 | Q92796-2 | 0 | 0 |
| DLGAP4 | Q9Y2H0-1 | 0 | 0 |
| DLST | P36957 | 386500.84 | 0 |
| DLST | P36957-2 | 0 | 0 |
| DMAC1 | Q96GE9-2 | 0 | 0 |
| DMAC2L | Q99766 | 0 | 0 |
| DMAP1 | Q9NPF5 | 0 | 0 |
| DMD | P11532-11 | 241378.81 | 48505.164 |
| DMD | P11532 | 88852.375 | 88909.33 |
| DMKN | Q6E0U4-16 | 0 | 0 |
| DMPK | Q09013-11 | 0 | 0 |
| DMTN | Q08495-2 | 0 | 0 |
| DNAAF5 | Q86Y56 | 0 | 0 |
| DNAJA1 | P31689 | 304966.754 | 55924.816 |
| DNAJA2 | O60884 | 540146.775 | 534431.51 |
| DNAJA3 | Q96EY1 | 0 | 34992.457 |
| DNAJA3 | Q96EY1-2 | 0 | 34994.223 |
| DNAJA4 | Q8WW22-2 | 0 | 0 |
| DNAJB1 | P25685 | 0 | 0 |
| DNAJB1 | P25685-2 | 0 | 0 |
| DNAJB11 | Q9UBS4 | 0 | 0 |
| DNAJB2 | P25686-2 | 0 | 0 |
| DNAJB4 | Q9UDY4 | 320613.22 | 0 |
| DNAJB5 | O75953-4 | 0 | 0 |
| DNAJB6 | O75190-3 | 137142.83 | 0 |
| DNAJB6 | O75190 | 67739.06 | 68724.1 |
| DNAJC10 | Q8IXB1 | 0 | 0 |
| DNAJC10 | Q8IXB1-2 | 0 | 0 |
| DNAJC11 | Q9NVH1-3 | 56772.246 | 70074.625 |
| DNAJC11 | Q9NVH1-2 | 0 | 0 |
| DNAJC13 | O75165 | 0 | 0 |
| DNAJC14 | Q6Y2X3 | 0 | 0 |
| DNAJC16 | Q9Y2G8 | 0 | 0 |
| DNAJC17 | Q9NVM6 | 0 | 0 |
| DNAJC19 | Q96DA6 | 0 | 0 |
| DNAJC2 | Q99543 | 0 | 0 |
| DNAJC3 | Q13217 | 144339.25 | 0 |
| DNAJC5 | Q9H3Z4 | 0 | 0 |

| Gene | ID | s4_44 | s4_45 |
| --- | --- | --- | --- |
| DNAJC7 | Q99615 | 149858.38 | 0 |
| DNAJC8 | O75937 | 203222.16 | 0 |
| DNAJC9 | Q8WXX5 | 0 | 0 |
| DNASE1L1 | P49184 | 0 | 0 |
| DNM1 | Q05193-3 | 0 | 0 |
| DNM1L | O00429-6 | 270953.22 | 0 |
| DNM1L | O00429-2 | 37036.99 | 27305.61 |
| DNM2 | P50570-2 | 269975.32 | 56249.457 |
| DNM2 | P50570-3 | 232131.48 | 0 |
| DNMBP | Q6XZF7 | 0 | 0 |
| DNMT1 | P26358-2 | 0 | 0 |
| DNMT3A | Q9Y6K1 | 0 | 0 |
| DNPEP | Q9ULA0 | 0 | 0 |
| DNPH1 | O43598 | 128119.58 | 0 |
| DNTTIP1 | Q9H147 | 0 | 0 |
| DNTTIP2 | Q5QJE6 | 0 | 0 |
| DOCK1 | Q14185 | 0 | 0 |
| DOCK7 | Q96N67-3 | 0 | 0 |
| DOCK7 | Q96N67-2 | 0 | 0 |
| DOCK9 | Q9BZ29-3 | 0 | 0 |
| DOLPP1 | Q86YN1 | 0 | 0 |
| DPAGT1 | Q9H3H5-2 | 0 | 0 |
| DPF2 | Q92785 | 0 | 0 |
| DPH5 | Q9H2P9-2 | 0 | 0 |
| DPH6 | Q7L8W6 | 0 | 0 |
| DPM1 | O60762 | 89183.94 | 0 |
| DPP3 | Q9NY33 | 122243.33 | 0 |
| DPP4 | P27487 | 0 | 0 |
| DPP7 | Q9UHL4 | 0 | 0 |
| DPP9 | Q86TI2-2 | 0 | 0 |
| DPT | Q07507 | 356300.72 | 240435.12 |
| DPY19L1 | Q2PZI1 | 0 | 0 |
| DPY19L3 | Q6ZPD9 | 0 | 0 |
| DPY19L4 | Q7Z388 | 0 | 0 |
| DPY30 | Q9C005 | 0 | 0 |
| DPYD | Q12882 | 0 | 0 |
| DPYS | Q14117 | 0 | 0 |
| DPYSL2 | Q16555 | 1249459.364 | 1024255.43 |
| DPYSL3 | Q14195-2 | 889092.86 | 965235.666 |
| DPYSL4 | O14531 | 0 | 0 |
| DPYSL5 | Q9BPU6 | 194681.06 | 0 |
| DR1 | Q01658 | 0 | 0 |
| DRAP1 | Q14919-2 | 0 | 0 |

| Gene | ID | s4_44 | s4_45 |
|---|---|---|---|
| DRG1 | Q9Y295 | 164132.25 | 0 |
| DRG2 | P55039 | 0 | 0 |
| DSC1 | Q08554-2 | 0 | 0 |
| DSC2 | Q02487-2 | 0 | 0 |
| DSC3 | Q14574-2 | 0 | 0 |
| DSG1 | Q02413 | 0 | 0 |
| DSG2 | Q14126 | 0 | 0 |
| DSG3 | P32926 | 0 | 0 |
| DSP | P15924 | 107225.945 | 0 |
| DSPP | Q9NZW4 | 0 | 0 |
| DST | Q03001 | 0 | 0 |
| DSTN | P60981 | 657664 | 293979.72 |
| DSTN | P60981-2 | 0 | 0 |
| DTD1 | Q8TEA8 | 197143.2 | 0 |
| DTD2 | Q96FN9 | 0 | 0 |
| DTNA | Q9Y4J8-12 | 76724.07 | 0 |
| DTNA | Q9Y4J8-13 | 0 | 0 |
| DTNA | Q9Y4J8 | 32306.225 | 0 |
| DTYMK | P23919-2 | 54627.414 | 0 |
| DUPD1 | Q68J44 | 0 | 0 |
| DUS2 | Q9NX74 | 0 | 0 |
| DUSP12 | Q9UNI6 | 0 | 0 |
| DUSP23 | Q9BVJ7 | 0 | 0 |
| DUSP27 | Q5VZP5 | 42908.543 | 40021.016 |
| DUSP28 | Q4G0W2 | 0 | 0 |
| DUSP3 | P51452 | 280025.56 | 0 |
| DUSP8 | Q13202 | 0 | 0 |
| DUT | P33316 | 238303.16 | 0 |
| DUT | P33316-2 | 0 | 0 |
| DVL2 | O14641 | 0 | 0 |
| DYNC1H1 | Q14204 | 660043.694 | 455784.615 |
| DYNC1I1 | O14576-2 | 0 | 0 |
| DYNC1I2 | Q13409-2 | 356873.4 | 0 |
| DYNC1I2 | Q13409 | 0 | 0 |
| DYNC1LI1 | Q9Y6G9 | 98041.76 | 0 |
| DYNC1LI2 | O43237 | 181803.97 | 0 |
| DYNC2H1 | Q8NCM8-2 | 0 | 0 |
| DYNLL1 | P63167 | 34758.027 | 38097.55 |
| DYNLL2 | Q96FJ2 | 0 | 0 |
| DYNLRB1 | Q9NP97 | 282995.16 | 0 |
| DYNLT1 | P63172 | 188086.8 | 0 |
| DYSF | O75923-2 | 618548.53 | 132735.15 |
| EARS2 | Q5JPH6-2 | 0 | 0 |

| Gene | ID | s4_44 | s4_45 |
| --- | --- | ---: | ---: |
| EBF1 | Q9UH73 | 64971.938 | 75069.69 |
| EBF2 | Q9HAK2 | 64774.465 | 74610.734 |
| EBF3 | Q9H4W6-2 | 0 | 0 |
| EBF3 | Q9H4W6 | 58417.277 | 68405.266 |
| EBNA1BP2 | Q99848 | 0 | 0 |
| EBP | Q15125 | 0 | 0 |
| ECE1 | P42892 | 0 | 0 |
| ECH1 | Q13011 | 637743.06 | 1149408 |
| ECHDC1 | Q9NTX5-2 | 0 | 0 |
| ECHDC2 | Q86YB7 | 0 | 0 |
| ECHDC3 | Q96DC8 | 0 | 0 |
| ECHS1 | P30084 | 427961.7 | 1188645.2 |
| ECI1 | P42126 | 316215.75 | 701926.6 |
| ECI1 | P42126-2 | 0 | 0 |
| ECI2 | O75521-2 | 113910.29 | 0 |
| ECM1 | Q16610-4 | 0 | 0 |
| ECM2 | O94769 | 43967.316 | 48830.14 |
| ECPAS | Q5VYK3 | 158699.62 | 0 |
| ECSIT | Q9BQ95 | 0 | 0 |
| EDC3 | Q96F86 | 0 | 0 |
| EDC4 | Q6P2E9 | 68131.8 | 66650.05 |
| EDF1 | O60869-2 | 0 | 0 |
| EDIL3 | O43854-2 | 0 | 0 |
| EEA1 | Q15075 | 283805.44 | 353094.28 |
| EEF1A1 | P68104 | 5391593.74 | 6336996.7 |
| EEF1A1P5 | Q5VTE0 | 4882379 | 5972302 |
| EEF1A2 | Q05639 | 4568359.87 | 4430813.14 |
| EEF1AKMT2 | Q5JPI9 | 0 | 0 |
| EEF1AKNMT | Q8N6R0-3 | 0 | 0 |
| EEF1B2 | P24534 | 351108.8 | 0 |
| EEF1D | P29692 | 136138.44 | 0 |
| EEF1D | P29692-3 | 136094.55 | 0 |
| EEF1D | P29692-2 | 0 | 0 |
| EEF1E1 | O43324 | 148759.53 | 0 |
| EEF1G | P26641 | 448718.44 | 0 |
| EEF2 | P13639 | 1887368.99 | 2051149.41 |
| EEFSEC | P57772 | 54892.562 | 0 |
| EFEMP1 | Q12805-2 | 0 | 0 |
| EFEMP2 | O95967 | 186018.1 | 91304.11 |
| EFHD1 | Q9BUP0 | 40716.887 | 387851.34 |
| EFHD2 | Q96C19 | 0 | 0 |
| EFL1 | Q7Z2Z2 | 114146.516 | 0 |
| EFNB1 | P98172 | 0 | 0 |

| Gene | ID | s4_44 | s4_45 |
| --- | --- | --- | --- |
| EFR3A | Q14156-2 | 0 | 0 |
| EFTUD2 | Q15029 | 507354.4 | 0 |
| EFTUD2 | Q15029-2 | 74823.27 | 77991.125 |
| EGFL7 | Q9UHF1 | 0 | 0 |
| EGFLAM | Q63HQ2-2 | 0 | 0 |
| EGFR | P00533 | 0 | 0 |
| EGFR | P00533-3 | 0 | 0 |
| EGLN1 | Q9GZT9-2 | 0 | 0 |
| EHBP1 | Q8NDI1-2 | 0 | 0 |
| EHBP1L1 | Q8N3D4 | 324507.006 | 50406.57 |
| EHD1 | Q9H4M9 | 892139.466 | 493163.5 |
| EHD2 | Q9NZN4 | 244511.58 | 388075.47 |
| EHD2 | Q9NZN4-2 | 0 | 0 |
| EHD4 | Q9H223 | 228513.69 | 0 |
| EHMT1 | Q9H9B1 | 0 | 0 |
| EHMT2 | Q96KQ7 | 0 | 0 |
| EHMT2 | Q96KQ7-2 | 0 | 0 |
| EI24 | O14681 | 0 | 0 |
| EIF1 | P41567 | 425893.97 | 0 |
| EIF1AX | P47813 | 203577.11 | 0 |
| EIF1B | O60739 | 186186.1 | 0 |
| EIF2A | Q9BY44-3 | 78733.65 | 0 |
| EIF2AK2 | P19525 | 130350.17 | 271882.44 |
| EIF2AK4 | Q9P2K8-2 | 0 | 0 |
| EIF2B1 | Q14232 | 114284.57 | 0 |
| EIF2B2 | P49770 | 1224355.5 | 0 |
| EIF2B3 | Q9NR50-2 | 0 | 0 |
| EIF2B4 | Q9UI10 | 0 | 0 |
| EIF2B5 | Q13144 | 0 | 0 |
| EIF2D | P41214-2 | 0 | 0 |
| EIF2S1 | P05198 | 464931.75 | 715073.56 |
| EIF2S2 | P20042 | 165033.86 | 0 |
| EIF2S3 | P41091 | 351201.56 | 0 |
| EIF3A | Q14152 | 356567.835 | 479403.05 |
| EIF3B | P55884-2 | 251407.12 | 496021.3 |
| EIF3CL | B5ME19 | 167577.3 | 0 |
| EIF3D | O15371-3 | 282951.55 | 56865.785 |
| EIF3D | O15371-2 | 0 | 0 |
| EIF3E | P60228 | 178497.84 | 0 |
| EIF3F | O00303 | 142782.92 | 0 |
| EIF3G | O75821 | 169048.66 | 0 |
| EIF3H | O15372 | 375762.12 | 0 |
| EIF3I | Q13347 | 406310.115 | 310823.66 |

| Gene | ID | s4_44 | s4_45 |
| --- | --- | --- | --- |
| EIF3J | O75822-3 | 100002.44 | 0 |
| EIF3K | Q9UBQ5 | 267804.28 | 0 |
| EIF3K | Q9UBQ5-2 | 0 | 0 |
| EIF3L | Q9Y262-2 | 156052.98 | 0 |
| EIF3M | Q7L2H7 | 374834.44 | 505548.5 |
| EIF4A1 | P60842 | 1161055.52 | 819106.698 |
| EIF4A2 | Q14240-2 | 923420.5 | 742856.75 |
| EIF4A3 | P38919 | 411954.215 | 413308.07 |
| EIF4B | P23588-2 | 111681.305 | 0 |
| EIF4B | P23588 | 0 | 0 |
| EIF4E | P06730-2 | 0 | 0 |
| EIF4E2 | O60573-2 | 0 | 0 |
| EIF4ENIF1 | Q9NRA8-3 | 0 | 0 |
| EIF4ENIF1 | Q9NRA8-2 | 0 | 0 |
| EIF4G1 | Q04637-3 | 107131.89 | 0 |
| EIF4G1 | Q04637 | 0 | 0 |
| EIF4G2 | P78344 | 242042.86 | 58767.906 |
| EIF4G3 | O43432-3 | 94339.45 | 46423.074 |
| EIF4H | Q15056-2 | 403886.4 | 0 |
| EIF5 | P55010 | 298706.88 | 347170.03 |
| EIF5A | P63241-2 | 894664.75 | 1103596.4 |
| EIF5A | P63241 | 20201.096 | 0 |
| EIF5B | O60841 | 161466.34 | 0 |
| EIF6 | P56537 | 316720.38 | 388917.3 |
| EIPR1 | Q53HC9 | 0 | 0 |
| ELAC2 | Q9BQ52-4 | 0 | 0 |
| ELAC2 | Q9BQ52-2 | 0 | 0 |
| ELANE | P08246 | 0 | 0 |
| ELAVL1 | Q15717 | 168400 | 521077.34 |
| ELAVL1 | Q15717-2 | 0 | 0 |
| ELAVL3 | Q14576-2 | 0 | 0 |
| ELAVL4 | P26378-4 | 0 | 0 |
| ELL2 | O00472-2 | 0 | 0 |
| ELMO1 | Q92556 | 0 | 0 |
| ELMO2 | Q96JJ3-3 | 0 | 0 |
| ELMOD2 | Q8IZ81 | 0 | 0 |
| ELN | P15502-10 | 0 | 72600.77 |
| ELOA | Q14241 | 0 | 0 |
| ELOB | Q15370 | 192797.685 | 0 |
| ELOC | Q15369 | 192324.58 | 0 |
| ELOVL1 | Q9BW60-2 | 0 | 0 |
| ELOVL5 | Q9NYP7-2 | 0 | 0 |
| ELP1 | O95163 | 0 | 0 |

| Gene | ID | s4_44 | s4_45 |
| --- | --- | --- | --- |
| ELP2 | Q6IA86-2 | 0 | 0 |
| ELP3 | Q9H9T3-2 | 0 | 0 |
| ELP4 | Q96EB1-2 | 0 | 0 |
| EMC1 | Q8N766-2 | 0 | 25580.852 |
| EMC10 | Q5UCC4-2 | 0 | 0 |
| EMC2 | Q15006 | 0 | 0 |
| EMC3 | Q9P0I2-2 | 0 | 0 |
| EMC4 | Q5J8M3 | 0 | 0 |
| EMC7 | Q9NPA0 | 0 | 0 |
| EMC8 | O43402 | 43442.1 | 46678.953 |
| EMD | P50402 | 0 | 32046.965 |
| EMG1 | Q92979 | 0 | 0 |
| EMILIN1 | Q9Y6C2 | 511836.58 | 438417.78 |
| EMILIN2 | Q9BXX0 | 138241.48 | 90599.43 |
| EMILIN3 | Q9NT22 | 226499.95 | 273144.91 |
| EML1 | O00423 | 112195.875 | 0 |
| EML1 | O00423-3 | 0 | 0 |
| EML2 | O95834-2 | 0 | 0 |
| EML3 | Q32P44-2 | 0 | 0 |
| EML4 | Q9HC35 | 0 | 0 |
| EML4 | Q9HC35-2 | 0 | 0 |
| EMP3 | P54852 | 0 | 0 |
| EMSY | Q7Z589-4 | 0 | 0 |
| ENAH | Q8N8S7-2 | 0 | 0 |
| ENDOD1 | O94919 | 261904.95 | 58820.4 |
| ENDOG | Q14249 | 0 | 0 |
| ENG | P17813-2 | 0 | 0 |
| ENGASE | Q8NFI3 | 0 | 0 |
| ENO1 | P06733 | 34904238.64 | 34665618.14 |
| ENO2 | P09104 | 19825652 | 27972304 |
| ENO2 | P09104-2 | 181521.81 | 147274.02 |
| ENO3 | P13929 | 21803557.72 | 15860054.77 |
| ENOPH1 | Q9UHY7 | 371276.72 | 0 |
| ENOPH1 | Q9UHY7-2 | 0 | 0 |
| ENOSF1 | Q7L5Y1-2 | 0 | 0 |
| ENPEP | Q07075 | 0 | 0 |
| ENPP1 | P22413 | 71180 | 0 |
| ENPP2 | Q13822-2 | 0 | 0 |
| ENPP6 | Q6UWR7 | 0 | 0 |
| ENPP7 | Q6UWV6 | 0 | 0 |
| ENSA | O43768-2 | 0 | 0 |
| ENTPD2 | Q9Y5L3-2 | 0 | 0 |
| ENTPD5 | O75356 | 0 | 0 |

| Gene | ID | s4_44 | s4_45 |
| --- | --- | --- | --- |
| ENY2 | Q9NPA8-2 | 0 | 0 |
| EOGT | Q5NDL2 | 0 | 0 |
| EOMES | O95936-2 | 0 | 0 |
| EOMES | O95936-4 | 0 | 0 |
| EP300 | Q09472 | 0 | 0 |
| EP400 | Q96L91-2 | 0 | 0 |
| EPB41 | P11171-2 | 175118.475 | 71063.63 |
| EPB41L1 | Q9H4G0-4 | 0 | 0 |
| EPB41L1 | Q9H4G0-2 | 0 | 81547.555 |
| EPB41L2 | O43491 | 447819.71 | 1205725.68 |
| EPB41L2 | O43491-4 | 318517.28 | 1119073.1 |
| EPB41L3 | Q9Y2J2 | 248681.82 | 638347.06 |
| EPB41L3 | Q9Y2J2-2 | 244682.606 | 638788.39 |
| EPB41L3 | Q9Y2J2-4 | 63469.605 | 72922.52 |
| EPB41L5 | Q9HCM4-3 | 0 | 0 |
| EPB42 | P16452-2 | 0 | 0 |
| EPDR1 | Q9UM22-3 | 279220.12 | 0 |
| EPHA2 | P29317 | 0 | 0 |
| EPHA4 | P54764-2 | 0 | 0 |
| EPHA7 | Q15375-2 | 0 | 0 |
| EPHB2 | P29323-2 | 0 | 0 |
| EPHB3 | P54753 | 0 | 0 |
| EPHB4 | P54760 | 0 | 0 |
| EPHX1 | P07099 | 125807.14 | 0 |
| EPHX2 | P34913-2 | 0 | 0 |
| EPM2A | O95278-2 | 0 | 0 |
| EPM2A | O95278-4 | 0 | 0 |
| EPM2AIP1 | Q7L775 | 121997.97 | 0 |
| EPN1 | Q9Y6I3-1 | 0 | 0 |
| EPN1 | Q9Y6I3 | 0 | 0 |
| EPPK1 | P58107 | 851686.78 | 296364.74 |
| EPRS1 | P07814 | 223937.89 | 338199.5 |
| EPS15 | P42566 | 70448.42 | 0 |
| EPS15L1 | Q9UBC2-2 | 190431.262 | 55947.773 |
| EPS8 | Q12929 | 0 | 0 |
| EPYC | Q99645 | 0 | 0 |
| ERAP1 | Q9NZ08-2 | 98462.66 | 0 |
| ERAP2 | Q6P179 | 0 | 0 |
| ERBB2 | P04626-4 | 0 | 0 |
| ERBB2 | P04626-2 | 0 | 0 |
| ERBIN | Q96RT1-2 | 0 | 0 |
| ERC1 | Q8IUD2-2 | 0 | 0 |
| ERCC2 | P18074 | 0 | 0 |

| Gene | ID | s4_44 | s4_45 |
| --- | --- | --- | --- |
| ERCC3 | P19447 | 0 | 0 |
| ERCC4 | Q92889 | 0 | 0 |
| ERF | P50548-2 | 0 | 0 |
| ERG | P11308-5 | 0 | 0 |
| ERG28 | Q9UKR5 | 0 | 0 |
| ERGIC1 | Q969X5-2 | 0 | 0 |
| ERGIC1 | Q969X5 | 0 | 0 |
| ERGIC2 | Q96RQ1 | 0 | 0 |
| ERGIC3 | Q9Y282-2 | 0 | 0 |
| ERH | P84090 | 92820.734 | 27019.5 |
| ERI3 | O43414-2 | 0 | 0 |
| ERLEC1 | Q96DZ1-2 | 0 | 51466.582 |
| ERLIN1 | O75477 | 67260.79 | 64725.97 |
| ERLIN2 | O94905 | 236836.48 | 106063.04 |
| ERMP1 | Q7Z2K6 | 0 | 0 |
| ERO1A | Q96HE7 | 103150.67 | 0 |
| ERP29 | P30040 | 341246.03 | 0 |
| ERP44 | Q9BS26 | 179187.34 | 367146.25 |
| ESD | P10768 | 477395.84 | 743046.03 |
| ESF1 | Q9H501 | 0 | 0 |
| ESS2 | Q96DF8 | 0 | 0 |
| ESYT1 | Q9BSJ8-2 | 297008.96 | 57709.727 |
| ESYT2 | A0FGR8-6 | 0 | 79523.664 |
| ETF1 | P62495-2 | 266210 | 0 |
| ETFA | P13804 | 418719.8 | 794676.94 |
| ETFA | P13804-2 | 0 | 0 |
| ETFB | P38117-2 | 0 | 0 |
| ETFDH | Q16134 | 107763.05 | 0 |
| ETFDH | Q16134-3 | 0 | 0 |
| ETHE1 | O95571 | 107584.2 | 0 |
| EVA1B | Q9NVM1 | 0 | 0 |
| EVI5L | Q96CN4-2 | 0 | 0 |
| EVPL | Q92817 | 0 | 0 |
| EWSR1 | Q01844-3 | 44177.812 | 46162.227 |
| EXOC1 | Q9NV70-2 | 0 | 0 |
| EXOC2 | Q96KP1 | 95133.89 | 0 |
| EXOC3 | O60645 | 0 | 0 |
| EXOC4 | Q96A65 | 93298.48 | 0 |
| EXOC5 | O00471 | 0 | 0 |
| EXOC6B | Q9Y2D4 | 0 | 0 |
| EXOC7 | Q9UPT5-1 | 119051.336 | 0 |
| EXOC8 | Q8IYI6 | 103522.766 | 0 |
| EXOG | Q9Y2C4-3 | 0 | 0 |

| Gene | ID | s4_44 | s4_45 |
| --- | --- | --- | --- |
| EXOSC1 | Q9Y3B2 | 0 | 0 |
| EXOSC10 | Q01780 | 0 | 0 |
| EXOSC2 | Q13868 | 0 | 0 |
| EXOSC2 | Q13868-2 | 0 | 0 |
| EXOSC3 | Q9NQT5 | 0 | 0 |
| EXOSC4 | Q9NPD3 | 0 | 0 |
| EXOSC5 | Q9NQT4 | 0 | 0 |
| EXOSC6 | Q5RKV6 | 0 | 0 |
| EXOSC7 | Q15024 | 0 | 0 |
| EXOSC8 | Q96B26 | 0 | 0 |
| EXOSC9 | Q06265-2 | 0 | 0 |
| EXPH5 | Q8NEV8-2 | 0 | 0 |
| EXT1 | Q16394 | 0 | 0 |
| EXT2 | Q93063-2 | 0 | 0 |
| EXTL2 | Q9UBQ6 | 0 | 0 |
| EYA3 | Q99504-5 | 0 | 0 |
| EYA3 | Q99504-2 | 0 | 0 |
| EYA4 | O95677-2 | 0 | 0 |
| EZH2 | Q15910-2 | 0 | 0 |
| EZR | P15311 | 549073.195 | 574054.1 |
| F10 | P00742 | 0 | 0 |
| F13A1 | P00488 | 423014.37 | 421449.85 |
| F2 | P00734 | 0 | 0 |
| F8A1 | P23610 | 0 | 0 |
| FABP1 | P07148 | 83898.164 | 0 |
| FABP3 | P05413 | 636048.06 | 818068 |
| FABP4 | P15090 | 1124657.2 | 477274.22 |
| FABP5 | Q01469 | 386429.78 | 694160.4 |
| FABP7 | O15540 | 0 | 0 |
| FADD | Q13158 | 0 | 0 |
| FAF1 | Q9UNN5 | 0 | 0 |
| FAF2 | Q96CS3 | 0 | 0 |
| FAH | P16930 | 330359.1 | 0 |
| FAHD1 | Q6P587 | 447938 | 0 |
| FAHD1 | Q6P587-2 | 0 | 0 |
| FAHD2A | Q96GK7 | 104208.24 | 0 |
| FAHD2B | Q6P2I3 | 104423.836 | 0 |
| FAM107B | Q9H098 | 0 | 0 |
| FAM114A1 | Q8IWE2 | 205092.9 | 244624.25 |
| FAM114A1 | Q8IWE2-2 | 0 | 0 |
| FAM114A2 | Q9NRY5 | 0 | 0 |
| FAM118B | Q9BPY3 | 0 | 0 |
| FAM120A | Q9NZB2-4 | 0 | 0 |

| Gene | ID | s4_44 | s4_45 |
|---|---|---|---|
| FAM120C | Q9NX05 | 0 | 0 |
| FAM126A | Q9BYI3-3 | 0 | 0 |
| FAM160B1 | Q5W0V3-2 | 0 | 0 |
| FAM162A | Q96A26 | 0 | 0 |
| FAM168A | Q92567-2 | 0 | 0 |
| FAM168B | A1KXE4-2 | 0 | 0 |
| FAM169A | Q9Y6X4 | 0 | 0 |
| FAM171A1 | Q5VUB5 | 0 | 0 |
| FAM171A2 | A8MVW0 | 0 | 0 |
| FAM172A | Q8WUF8-2 | 0 | 0 |
| FAM177A1 | Q8N128-2 | 0 | 0 |
| FAM180B | Q6P0A1 | 0 | 0 |
| FAM186B | Q8IYM0-2 | 0 | 0 |
| FAM20B | O75063 | 0 | 0 |
| FAM210A | Q96ND0 | 0 | 0 |
| FAM234A | Q9H0X4-2 | 0 | 0 |
| FAM3C | Q92520 | 215329.33 | 55129.27 |
| FAM50A | Q14320 | 0 | 0 |
| FAM8A1 | Q9UBU6 | 0 | 0 |
| FAM91A1 | Q658Y4 | 0 | 0 |
| FAM98A | Q8NCA5 | 0 | 0 |
| FAM98B | Q52LJ0-1 | 0 | 0 |
| FAM98B | Q52LJ0 | 0 | 0 |
| FAP | Q12884 | 124990.85 | 0 |
| FAP | Q12884-2 | 0 | 0 |
| FARP1 | Q9Y4F1 | 207290.88 | 0 |
| FARP1 | Q9Y4F1-2 | 0 | 0 |
| FARSA | Q9Y285 | 189791.97 | 384403.8 |
| FARSA | Q9Y285-2 | 0 | 0 |
| FARSB | Q9NSD9 | 182038.62 | 228407.73 |
| FASN | P49327 | 258322.31 | 437575.2 |
| FAT3 | Q8TDW7-1 | 0 | 0 |
| FAT4 | Q6V0I7 | 0 | 0 |
| FAT4 | Q6V0I7-3 | 0 | 0 |
| FAU | P62861 | 0 | 0 |
| FBF1 | Q8TES7-2 | 0 | 0 |
| FBL | P22087 | 523243.06 | 698255.7 |
| FBLIM1 | Q8WUP2-3 | 0 | 0 |
| FBLN1 | P23142 | 439019.5 | 85722.81 |
| FBLN1 | P23142-4 | 419152.05 | 485146.505 |
| FBLN2 | P98095-2 | 85733.86 | 79538.766 |
| FBLN5 | Q9UBX5 | 0 | 76198.17 |
| FBLN7 | Q53RD9-2 | 0 | 0 |

| Gene | ID | s4_44 | s4_45 |
| --- | --- | --- | --- |
| FBLN7 | Q53RD9-3 | 0 | 0 |
| FBN1 | P35555 | 312316.39 | 139441.9 |
| FBN2 | P35556 | 95569.73 | 122772.19 |
| FBN3 | Q75N90 | 0 | 0 |
| FBP1 | P09467 | 0 | 0 |
| FBP2 | O00757 | 592621.06 | 0 |
| FBXL12 | Q9NXK8-2 | 0 | 0 |
| FBXL18 | Q96ME1-4 | 0 | 0 |
| FBXO22 | Q8NEZ5 | 0 | 0 |
| FBXO22 | Q8NEZ5-2 | 0 | 0 |
| FBXW12 | Q6X9E4-2 | 0 | 0 |
| FBXW8 | Q8N3Y1-2 | 0 | 0 |
| FCGBP | Q9Y6R7 | 0 | 0 |
| FCGRT | P55899 | 122605.74 | 0 |
| FCHSD1 | Q86WN1-3 | 0 | 0 |
| FCN1 | O00602 | 0 | 0 |
| FDFT1 | P37268-5 | 0 | 0 |
| FDPS | P14324-2 | 0 | 0 |
| FDX1 | P10109 | 0 | 0 |
| FDX2 | Q6P4F2 | 0 | 0 |
| FECH | P22830-2 | 0 | 0 |
| FEN1 | P39748 | 0 | 0 |
| FER | P16591-2 | 0 | 0 |
| FERMT2 | Q96AC1-3 | 170660.1 | 0 |
| FERMT2 | Q96AC1-2 | 0 | 0 |
| FERMT3 | Q86UX7-2 | 0 | 0 |
| FGA | P02671-2 | 483939.63 | 902923.32 |
| FGA | P02671 | 151228.05 | 283947.38 |
| FGB | P02675 | 1391974.35 | 2151579.88 |
| FGF2 | P09038-1 | 0 | 0 |
| FGG | P02679-2 | 662584.02 | 1896702.67 |
| FGGY | Q96C11-3 | 0 | 0 |
| FGL2 | Q14314 | 0 | 0 |
| FH | P07954-2 | 399430.9 | 1277314.2 |
| FHL1 | Q13642-1 | 2777938.49 | 4944548.66 |
| FHL2 | Q14192 | 0 | 0 |
| FHL3 | Q13643 | 354678.6 | 128868.98 |
| FHOD1 | Q9Y613 | 0 | 0 |
| FIBIN | Q8TAL6 | 0 | 0 |
| FIBP | O43427-2 | 0 | 0 |
| FILIP1 | Q7Z7B0-2 | 47644.06 | 43324.27 |
| FIP1L1 | Q6UN15-3 | 0 | 0 |
| FIP1L1 | Q6UN15-5 | 0 | 0 |

| Gene | ID | s4_44 | s4_45 |
| --- | --- | --- | --- |
| FIS1 | Q9Y3D6 | 0 | 0 |
| FITM1 | A5D6W6 | 0 | 0 |
| FITM2 | Q8N6M3 | 0 | 0 |
| FKBP10 | Q96AY3 | 266683.94 | 860120.3 |
| FKBP11 | Q9NYL4-2 | 0 | 0 |
| FKBP14 | Q9NWM8 | 0 | 0 |
| FKBP15 | Q5T1M5-2 | 0 | 0 |
| FKBP15 | Q5T1M5 | 0 | 35227.312 |
| FKBP1A | P62942 | 248268.34 | 0 |
| FKBP2 | P26885 | 364559.6 | 0 |
| FKBP3 | Q00688 | 24092.393 | 291515.9 |
| FKBP4 | Q02790 | 470808 | 0 |
| FKBP5 | Q13451 | 0 | 0 |
| FKBP7 | Q9Y680-3 | 79389.78 | 0 |
| FKBP8 | Q14318-2 | 60842.242 | 63087.695 |
| FKBP9 | O95302 | 378017.44 | 972363.75 |
| FKBP9 | O95302-3 | 0 | 0 |
| FLAD1 | Q8NFF5-2 | 0 | 0 |
| FLCN | Q8NFG4 | 0 | 0 |
| FLG | P20930 | 0 | 0 |
| FLG2 | Q5D862 | 0 | 0 |
| FLI1 | Q01543-2 | 0 | 0 |
| FLII | Q13045-2 | 152420.08 | 0 |
| FLII | Q13045-3 | 35244.773 | 0 |
| FLNA | P21333-2 | 1073492.24 | 1853058.606 |
| FLNB | O75369-2 | 1517174.26 | 1434581.16 |
| FLNB | O75369-8 | 315324.72 | 279867.34 |
| FLNC | Q14315 | 4598499.43 | 4173296.84 |
| FLNC | Q14315-2 | 2175641.05 | 1904266.34 |
| FLOT1 | O75955 | 191159.762 | 79563.508 |
| FLOT2 | Q14254 | 77574.57 | 59913.023 |
| FLRT2 | O43155 | 0 | 0 |
| FLVCR1 | Q9Y5Y0-2 | 0 | 0 |
| FLVCR2 | Q9UPI3 | 0 | 38542.812 |
| FMNL2 | Q96PY5-3 | 0 | 0 |
| FMNL3 | Q8IVF7-2 | 0 | 0 |
| FMOD | Q06828 | 388506.07 | 2670506.22 |
| FMR1 | Q06787-3 | 0 | 0 |
| FMR1 | Q06787-2 | 0 | 35474.695 |
| FN1 | P02751-1 | 728181.93 | 1026859.44 |
| FN1 | P02751 | 304771.1 | 426917.56 |
| FN1 | P02751-10 | 303889.78 | 427554.97 |
| FN3K | Q9H479 | 0 | 0 |

| Gene | ID | s4_44 | s4_45 |
| --- | --- | --- | --- |
| FN3KRP | Q9HA64 | 48017.14 | 0 |
| FNBP1 | Q96RU3-2 | 0 | 0 |
| FNBP1L | Q5T0N5-2 | 0 | 0 |
| FNBP4 | Q8N3X1-2 | 0 | 0 |
| FNDC1 | Q4ZHG4 | 485943.9 | 126312.39 |
| FNDC1 | Q4ZHG4-2 | 0 | 0 |
| FNDC3A | Q9Y2H6-2 | 0 | 0 |
| FNDC3B | Q53EP0 | 0 | 0 |
| FNTA | P49354 | 82439.4 | 0 |
| FNTB | P49356 | 0 | 0 |
| FNTB | P49356-2 | 0 | 0 |
| FOCAD | Q5VW36 | 0 | 0 |
| FOXC1 | Q12948 | 0 | 0 |
| FOXK1 | P85037 | 74203.89 | 74254.59 |
| FOXK1 | P85037-2 | 0 | 0 |
| FOXM1 | Q08050-2 | 0 | 0 |
| FOXO3 | O43524-2 | 0 | 0 |
| FOXP1 | Q9H334-4 | 0 | 0 |
| FOXP2 | O15409-4 | 0 | 0 |
| FOXP4 | Q8IVH2-2 | 0 | 0 |
| FRAS1 | Q86XX4-2 | 0 | 0 |
| FREM1 | Q5H8C1 | 0 | 0 |
| FREM2 | Q5SZK8-2 | 0 | 0 |
| FREM2 | Q5SZK8 | 0 | 0 |
| FRG1 | Q14331 | 0 | 0 |
| FRMD3 | A2A2Y4-2 | 0 | 0 |
| FRMD4A | Q9P2Q2 | 0 | 0 |
| FRY | Q5TBA9 | 0 | 0 |
| FRYL | O94915 | 0 | 0 |
| FRZB | Q92765 | 0 | 0 |
| FSCN1 | Q16658 | 2708103.71 | 1545167.116 |
| FSCN2 | O14926-2 | 41986.63 | 0 |
| FSD1 | Q9BTV5 | 0 | 0 |
| FSD1L | Q9BXM9-2 | 0 | 0 |
| FSD2 | A1L4K1-2 | 0 | 0 |
| FSTL1 | Q12841-2 | 0 | 0 |
| FTH1 | P02794 | 147474.7 | 584806 |
| FTL | P02792 | 100154.66 | 578630.75 |
| FTO | Q9C0B1 | 161777.75 | 0 |
| FTSJ3 | Q8IY81 | 0 | 0 |
| FUBP1 | Q96AE4 | 317999.95 | 522027.25 |
| FUBP1 | Q96AE4-2 | 317999.95 | 522027.25 |
| FUBP3 | Q96I24 | 57806.51 | 74648.98 |

| Gene | ID | s4_44 | s4_45 |
| --- | --- | --- | --- |
| FUCA1 | P04066 | 0 | 0 |
| FUCA2 | Q9BTY2-2 | 0 | 0 |
| FUNDC2 | Q9BWH2 | 0 | 0 |
| FUS | P35637-2 | 230663.22 | 0 |
| FUT11 | Q495W5-2 | 100225.43 | 0 |
| FXN | Q16595 | 0 | 0 |
| FXR1 | P51114 | 232106.09 | 374860.585 |
| FXR1 | P51114-2 | 0 | 0 |
| FXR2 | P51116 | 0 | 0 |
| FYCO1 | Q9BQS8-4 | 0 | 0 |
| FYN | P06241 | 0 | 0 |
| FYTTD1 | Q96QD9-2 | 0 | 0 |
| FYTTD1 | Q96QD9 | 91061.5 | 0 |
| FZD2 | Q14332 | 0 | 0 |
| G3BP1 | Q13283 | 303637.75 | 464991.16 |
| G3BP2 | Q9UN86 | 321936.2 | 0 |
| G3BP2 | Q9UN86-2 | 0 | 0 |
| G6PC3 | Q9BUM1 | 0 | 0 |
| G6PD | P11413-2 | 144313.25 | 0 |
| GAA | P10253 | 125049.01 | 0 |
| GAB1 | Q13480-2 | 0 | 0 |
| GABARAPL2 | P60520 | 0 | 0 |
| GABPA | Q06546 | 0 | 0 |
| GABPB1 | Q06547-2 | 0 | 0 |
| GADD45GIP1 | Q8TAE8 | 0 | 0 |
| GAK | O14976-2 | 0 | 0 |
| GALC | P54803 | 0 | 0 |
| GALC | P54803-4 | 0 | 0 |
| GALE | Q14376 | 143508.69 | 0 |
| GALK1 | P51570-2 | 127344.29 | 486560.16 |
| GALM | Q96C23 | 153069.36 | 0 |
| GALNS | P34059 | 0 | 0 |
| GALNT1 | Q10472 | 0 | 0 |
| GALNT2 | Q10471-2 | 0 | 0 |
| GALNT2 | Q10471 | 55506.95 | 58417.26 |
| GALT | P07902 | 0 | 0 |
| GAMT | Q14353 | 234378.02 | 593489.06 |
| GANAB | Q14697 | 616499.294 | 1011606.584 |
| GANAB | Q14697-2 | 566683.56 | 954975.94 |
| GAP43 | P17677-2 | 0 | 0 |
| GAPDH | P04406 | 19323508.43 | 28790095.27 |
| GAPDHS | O14556 | 0 | 0 |
| GAPVD1 | Q14C86-2 | 0 | 0 |

| Gene | ID | s4_44 | s4_45 |
|---|---|---|---|
| GAR1 | Q9NY12-2 | 0 | 0 |
| GARS1 | P41250 | 623027.3 | 260645.05 |
| GART | P22102 | 348041.16 | 386722.53 |
| GAS1 | P54826 | 0 | 0 |
| GAS2 | O43903 | 0 | 0 |
| GAS2L3 | Q86XJ1 | 0 | 0 |
| GATAD1 | Q8WUU5 | 0 | 0 |
| GATAD2A | Q86YP4-2 | 0 | 0 |
| GATAD2B | Q8WXI9 | 0 | 0 |
| GATD1 | Q8NB37 | 162338.48 | 0 |
| GATD1 | Q8NB37-2 | 0 | 0 |
| GATD3B | A0A0B4J2D5 | 286838.2 | 616679.3 |
| GATD3B | A0A0B4J2D5-2 | 0 | 0 |
| GATM | P50440-2 | 1033171.6 | 0 |
| GBA | P04062-2 | 0 | 0 |
| GBE1 | Q04446 | 0 | 0 |
| GBF1 | Q92538-2 | 20473.973 | 0 |
| GBP1 | P32455 | 0 | 0 |
| GBP3 | Q9H0R5-4 | 0 | 0 |
| GC | P02774-3 | 310541.44 | 697919.56 |
| GCA | P28676 | 0 | 0 |
| GCDH | Q92947 | 171865.5 | 354959.3 |
| GCHFR | P30047-2 | 0 | 0 |
| GCLC | P48506 | 0 | 0 |
| GCLM | P48507-2 | 0 | 0 |
| GCN1 | Q92616 | 69742.6 | 0 |
| GCSH | P23434 | 178163.23 | 0 |
| GDF5 | P43026 | 0 | 0 |
| GDI1 | P31150 | 864785.94 | 928645.3 |
| GDI2 | P50395 | 892543.1 | 1234147.5 |
| GDPD1 | Q8N9F7-2 | 0 | 0 |
| GEMIN4 | P57678 | 0 | 0 |
| GEMIN5 | Q8TEQ6 | 0 | 0 |
| GET3 | O43681 | 337352.1 | 0 |
| GET4 | Q7L5D6 | 118904.945 | 0 |
| GET4 | Q7L5D6-2 | 0 | 0 |
| GFM1 | Q96RP9-2 | 0 | 0 |
| GFM2 | Q969S9-2 | 0 | 0 |
| GFPT1 | Q06210-2 | 276074.9 | 0 |
| GFPT2 | O94808 | 86712.05 | 0 |
| GFRA1 | P56159-2 | 0 | 0 |
| GGA1 | Q9UJY5-3 | 0 | 0 |
| GGA1 | Q9UJY5-2 | 0 | 0 |

| Gene | ID | s4_44 | s4_45 |
| --- | --- | --- | --- |
| GGA2 | Q9UJY4 | 0 | 0 |
| GGACT | Q9BVM4 | 0 | 0 |
| GGCT | O75223 | 0 | 0 |
| GGCX | P38435-2 | 0 | 0 |
| GGH | Q92820 | 89725.93 | 362225.44 |
| GGT5 | P36269-2 | 0 | 0 |
| GHITM | Q9H3K2 | 0 | 0 |
| GID8 | Q9NWU2 | 0 | 0 |
| GIGYF2 | Q6Y7W6-3 | 0 | 0 |
| GIGYF2 | Q6Y7W6-4 | 0 | 0 |
| GIMAP4 | Q9NUV9 | 102164.65 | 0 |
| GINS1 | Q14691 | 0 | 0 |
| GINS2 | Q9Y248 | 0 | 0 |
| GINS3 | Q9BRX5-3 | 0 | 0 |
| GINS4 | Q9BRT9 | 0 | 0 |
| GIPC1 | O14908-2 | 0 | 0 |
| GIT1 | Q9Y2X7-3 | 85816.23 | 0 |
| GIT2 | Q14161-5 | 167014.31 | 0 |
| GIT2 | Q14161-3 | 54380.094 | 56822.14 |
| GLA | P06280 | 0 | 0 |
| GLB1 | P16278-3 | 0 | 0 |
| GLB1 | P16278-2 | 0 | 0 |
| GLCE | O94923 | 0 | 0 |
| GLE1 | Q53GS7-2 | 0 | 0 |
| GLG1 | Q92896-2 | 313178 | 0 |
| GLI3 | P10071 | 0 | 0 |
| GLIPR2 | Q9H4G4 | 687458.7 | 0 |
| GLMN | Q92990 | 0 | 0 |
| GLO1 | Q04760 | 542090.9 | 699314.4 |
| GLO1 | Q04760-2 | 0 | 0 |
| GLOD4 | Q9HC38-2 | 202541.81 | 287410.06 |
| GLRB | P48167-2 | 0 | 0 |
| GLRX | P35754 | 150209.33 | 0 |
| GLRX3 | O76003 | 206405.75 | 0 |
| GLRX5 | Q86SX6 | 0 | 0 |
| GLS | O94925-3 | 0 | 0 |
| GLT8D1 | Q68CQ7-2 | 0 | 0 |
| GLT8D2 | Q9H1C3 | 0 | 0 |
| GLTP | Q9NZD2 | 0 | 0 |
| GLUD1 | P00367 | 227033.86 | 284655 |
| GLUD1 | P00367-3 | 0 | 0 |
| GLUL | P15104 | 0 | 0 |
| GLYR1 | Q49A26-2 | 110605.53 | 0 |

| Gene | ID | s4_44 | s4_45 |
| --- | --- | ---: | ---: |
| GM2A | P17900 | 0 | 0 |
| GMDS | O60547-2 | 117140.71 | 0 |
| GMEB1 | Q9Y692-2 | 0 | 0 |
| GMEB2 | Q9UKD1 | 0 | 0 |
| GMFB | P60983 | 709939.2 | 625120.8 |
| GMFG | O60234 | 0 | 0 |
| GMPPA | Q96IJ6-2 | 0 | 0 |
| GMPPB | Q9Y5P6-2 | 117635.445 | 0 |
| GMPR | P36959 | 113218.76 | 0 |
| GMPR2 | Q9P2T1-2 | 66056.13 | 0 |
| GMPS | P49915 | 199816.62 | 0 |
| GMPS | P49915-2 | 0 | 0 |
| GNA11 | P29992 | 195530.89 | 0 |
| GNA13 | Q14344 | 0 | 0 |
| GNA14 | O95837 | 0 | 0 |
| GNAI1 | P63096 | 206443.5 | 0 |
| GNAI2 | P04899 | 548380.714 | 381206.043 |
| GNAI2 | P04899-4 | 547917.5 | 332040.6 |
| GNAI3 | P08754 | 313891.28 | 0 |
| GNAO1 | P09471-2 | 151322.38 | 0 |
| GNAQ | P50148 | 115853.48 | 0 |
| GNAS | Q5JWF2 | 240100.8 | 0 |
| GNAS | Q5JWF2-2 | 0 | 0 |
| GNAS | P63092-2 | 0 | 0 |
| GNB1 | P62873 | 959147.12 | 930678.764 |
| GNB2 | P62879 | 1102009.26 | 583970.55 |
| GNB4 | Q9HAV0 | 640539.7 | 0 |
| GNE | Q9Y223-2 | 0 | 0 |
| GNG12 | Q9UBI6 | 0 | 0 |
| GNG2 | P59768 | 0 | 0 |
| GNL1 | P36915 | 0 | 0 |
| GNL1 | P36915-2 | 0 | 0 |
| GNL2 | Q13823 | 0 | 0 |
| GNL3 | Q9BVP2-2 | 88304.56 | 0 |
| GNPAT | O15228-2 | 0 | 0 |
| GNPDA1 | P46926 | 243706.67 | 291092.1 |
| GNPDA1 | P46926-2 | 0 | 0 |
| GNPDA2 | Q8TDQ7-3 | 111183.555 | 240485.23 |
| GNPNAT1 | Q96EK6 | 0 | 0 |
| GNS | P15586 | 0 | 0 |
| GOLGA2 | Q08379-2 | 0 | 0 |
| GOLGA2 | Q08379 | 75920.1 | 89741.52 |
| GOLGA3 | Q08378-2 | 47864.97 | 54439.99 |

| Gene | ID | s4_44 | s4_45 |
| --- | --- | --- | --- |
| GOLGA4 | Q13439-3 | 0 | 0 |
| GOLGA5 | Q8TBA6-2 | 0 | 0 |
| GOLGA7 | Q7Z5G4 | 0 | 0 |
| GOLGB1 | Q14789-2 | 43666.15 | 43157.414 |
| GOLIM4 | O00461 | 0 | 0 |
| GOLM1 | Q8NBJ4-2 | 0 | 0 |
| GOLM2 | Q6P4E1-2 | 0 | 0 |
| GOLPH3 | Q9H4A6 | 0 | 0 |
| GOLT1B | Q9Y3E0 | 0 | 0 |
| GOPC | Q9HD26-2 | 0 | 0 |
| GORAB | Q5T7V8-2 | 0 | 0 |
| GORASP1 | Q9BQQ3-3 | 0 | 0 |
| GORASP2 | Q9H8Y8-3 | 139408.14 | 91084.35 |
| GORASP2 | Q9H8Y8-2 | 0 | 0 |
| GOSR1 | O95249-2 | 0 | 0 |
| GOSR2 | O14653-2 | 0 | 0 |
| GOT1 | P17174 | 815083.25 | 783146.9 |
| GOT2 | P00505 | 301241.75 | 616407.56 |
| GPAA1 | O43292-2 | 0 | 0 |
| GPAA1 | O43292 | 0 | 0 |
| GPATCH1 | Q9BRR8 | 0 | 0 |
| GPATCH8 | Q9UKJ3-2 | 0 | 0 |
| GPC1 | P35052 | 342055 | 0 |
| GPC3 | P51654-2 | 0 | 0 |
| GPC4 | O75487 | 276763.88 | 0 |
| GPC4 | O75487-2 | 0 | 0 |
| GPC6 | Q9Y625 | 150589.28 | 0 |
| GPCPD1 | Q9NPB8 | 0 | 0 |
| GPD1 | P21695 | 419788.97 | 545795.25 |
| GPD1 | P21695-2 | 0 | 0 |
| GPD1L | Q8N335 | 255121.72 | 342213.84 |
| GPD2 | P43304 | 0 | 0 |
| GPD2 | P43304-2 | 57715.13 | 62500.55 |
| GPHN | Q9NQX3-2 | 0 | 0 |
| GPI | P06744 | 905266.94 | 1074235.5 |
| GPKOW | Q92917 | 0 | 0 |
| GPM6B | Q13491-2 | 0 | 0 |
| GPN1 | Q9HCN4-5 | 0 | 0 |
| GPNMB | Q14956-2 | 0 | 0 |
| GPR180 | Q86V85 | 0 | 0 |
| GPR89A | B7ZAQ6-2 | 0 | 0 |
| GPS1 | Q13098-5 | 165494.67 | 0 |
| GPS2 | Q13227-2 | 0 | 0 |

| Gene | ID | s4_44 | s4_45 |
| --- | --- | --- | --- |
| GPSM1 | Q86YR5-4 | 0 | 0 |
| GPSM1 | Q86YR5 | 0 | 0 |
| GPT | P24298 | 0 | 0 |
| GPT2 | Q8TD30-2 | 0 | 0 |
| GPX1 | P07203 | 233744.58 | 0 |
| GPX3 | P22352 | 0 | 0 |
| GPX4 | P36969-2 | 0 | 0 |
| GPX7 | Q96SL4 | 1054598.5 | 0 |
| GPX8 | Q8TED1 | 0 | 0 |
| GRAMD1A | Q96CP6-2 | 0 | 0 |
| GRB2 | P62993 | 77856.41 | 0 |
| GRHPR | Q9UBQ7 | 369713.06 | 739003.8 |
| GRID1 | Q9ULK0 | 0 | 0 |
| GRIPAP1 | Q4V328 | 0 | 0 |
| GRK2 | P25098 | 0 | 0 |
| GRN | P28799-2 | 0 | 0 |
| GRPEL1 | Q9HAV7 | 0 | 0 |
| GRSF1 | Q12849 | 123376.01 | 0 |
| GRSF1 | Q12849-5 | 0 | 0 |
| GRWD1 | Q9BQ67 | 165836.53 | 0 |
| GSDMA | Q96QA5 | 0 | 0 |
| GSDMD | P57764 | 0 | 0 |
| GSDME | O60443 | 0 | 0 |
| GSK3A | P49840 | 0 | 0 |
| GSK3B | P49841-2 | 0 | 0 |
| GSKIP | Q9P0R6 | 0 | 0 |
| GSN | P06396 | 1391841.33 | 1190684.92 |
| GSPT1 | P15170-3 | 287912.84 | 0 |
| GSPT1 | P15170-2 | 0 | 0 |
| GSPT2 | Q8IYD1 | 109330.64 | 0 |
| GSR | P00390-2 | 220034.47 | 227825.83 |
| GSS | P48637 | 319727.66 | 337333.47 |
| GSS | P48637-2 | 0 | 0 |
| GSTA4 | O15217 | 0 | 0 |
| GSTK1 | Q9Y2Q3-2 | 0 | 0 |
| GSTM1 | P09488 | 190275.03 | 425604.1 |
| GSTM1 | P09488-2 | 0 | 0 |
| GSTM2 | P28161-2 | 1075521 | 1490697.5 |
| GSTM3 | P21266 | 265455.94 | 473306.2 |
| GSTM4 | Q03013-2 | 190275.03 | 425604.1 |
| GSTM5 | P46439 | 0 | 0 |
| GSTO1 | P78417 | 0 | 0 |
| GSTO1 | P78417-3 | 0 | 0 |

| Gene | ID | s4_44 | s4_45 |
|---|---|---|---|
| GSTP1 | P09211 | 1833988.62 | 5230939.355 |
| GSTT1 | P30711 | 0 | 0 |
| GSTT1 | P30711-2 | 0 | 0 |
| GSTT2 | P0CG29 | 0 | 0 |
| GSTZ1 | O43708-2 | 0 | 0 |
| GTF2A1 | P52655 | 0 | 0 |
| GTF2B | Q00403 | 0 | 0 |
| GTF2E1 | P29083 | 0 | 0 |
| GTF2E2 | P29084 | 0 | 0 |
| GTF2F1 | P35269 | 0 | 0 |
| GTF2F2 | P13984 | 0 | 0 |
| GTF2I | P78347-2 | 187017.97 | 0 |
| GTF3C1 | Q12789-3 | 0 | 0 |
| GTF3C2 | Q8WUA4 | 0 | 0 |
| GTF3C3 | Q9Y5Q9 | 0 | 0 |
| GTF3C4 | Q9UKN8 | 0 | 0 |
| GTF3C5 | Q9Y5Q8-2 | 0 | 0 |
| GTPBP1 | O00178 | 115315.87 | 0 |
| GTPBP10 | A4D1E9-2 | 0 | 0 |
| GTPBP4 | Q9BZE4 | 57395.043 | 47399.395 |
| GTPBP4 | Q9BZE4-2 | 0 | 0 |
| GTPBP6 | O43824 | 0 | 0 |
| GUF1 | Q8N442 | 0 | 0 |
| GUK1 | Q16774-2 | 0 | 0 |
| GULP1 | Q9UBP9-3 | 0 | 0 |
| GULP1 | Q9UBP9-2 | 0 | 0 |
| GUSB | P08236-2 | 0 | 0 |
| GXYLT1 | Q4G148-2 | 0 | 0 |
| GYG1 | P46976-2 | 0 | 0 |
| GYG2 | O15488-2 | 0 | 0 |
| GYPA | P02724-2 | 62989.824 | 50814.55 |
| GYPC | P04921-2 | 157583 | 0 |
| GYS1 | P13807 | 733508.949 | 741225.772 |
| H1-0 | P07305 | 493866.12 | 0 |
| H1-0 | P07305-2 | 0 | 0 |
| H1-1 | Q02539 | 0 | 0 |
| H1-10 | Q92522 | 578163.25 | 364376.94 |
| H1-2 | P16403 | 0 | 0 |
| H1-3 | P16402 | 0 | 0 |
| H1-4 | P10412 | 0 | 0 |
| H1-5 | P16401 | 0 | 0 |
| H1-6 | P22492 | 0 | 0 |
| H2AC20 | Q16777 | 47477765.27 | 75520728.78 |

| Gene | ID | s4_44 | s4_45 |
| --- | --- | --- | --- |
| H2AC21 | Q8IUE6 | 55839958.12 | 75571940.19 |
| H2AC4 | P04908 | 47477765.27 | 75520728.78 |
| H2AX | P16104 | 51378463.5 | 75571940.19 |
| H2AZ1 | P0C0S5 | 113157.79 | 0 |
| H2BC12 | O60814 | 13741582.33 | 32196586.52 |
| H2BC20P | Q6DN03 | 113298.29 | 0 |
| H2BC5 | P58876 | 0 | 0 |
| H3-3A | P84243 | 300621.9 | 0 |
| H3C1 | P68431 | 482501.42 | 1183414.32 |
| H3C15 | Q71DI3 | 101012.945 | 0 |
| H4C1 | P62805 | 1665631.77 | 2255312.26 |
| H6PD | O95479-2 | 107206.59 | 0 |
| HAAO | P46952 | 91237.89 | 0 |
| HACD1 | B0YJ81 | 0 | 0 |
| HACD2 | Q6Y1H2 | 0 | 0 |
| HACD3 | Q9P035 | 467276.455 | 96552.695 |
| HADH | Q16836-2 | 549848.5 | 1816104.5 |
| HADHA | P40939 | 1162269.77 | 1478931.74 |
| HADHB | P55084-2 | 470739.88 | 1063719.5 |
| HAGH | Q16775-2 | 109404 | 0 |
| HAL | P42357-2 | 0 | 0 |
| HAPLN1 | P10915 | 0 | 0 |
| HAPLN3 | Q96S86 | 0 | 0 |
| HARS | P12081 | 378223.16 | 0 |
| HARS2 | P49590-2 | 134118.52 | 0 |
| HAT1 | O14929 | 95664.07 | 0 |
| HAT1 | O14929-2 | 0 | 0 |
| HAUS1 | Q96CS2 | 0 | 0 |
| HAUS3 | Q68CZ6 | 0 | 0 |
| HAUS4 | Q9H6D7-2 | 0 | 0 |
| HAUS6 | Q7Z4H7-2 | 0 | 0 |
| HBA1 | P69905 | 45582823.92 | 110769054.9 |
| HBB | P68871 | 12643692.18 | 102522862.5 |
| HBD | P02042 | 7841564.13 | 71283085.02 |
| HBE1 | P02100 | 1089976.1 | 21237926 |
| HBG1 | P69891 | 38739394.1 | 66755733.9 |
| HBG2 | P69892 | 40208808.06 | 68783032.1 |
| HBM | Q6B0K9 | 0 | 0 |
| HBQ1 | P09105 | 0 | 0 |
| HBS1L | Q9Y450-4 | 0 | 0 |
| HBZ | P02008 | 29935.693 | 283316.25 |
| HCCS | P53701 | 0 | 0 |
| HCFC1 | P51610 | 82843.516 | 99240.28 |

| Gene | ID | s4_44 | s4_45 |
| --- | --- | --- | --- |
| HCFC1 | P51610-2 | 0 | 0 |
| HCFC2 | Q9Y5Z7 | 0 | 0 |
| HCLS1 | P14317 | 0 | 0 |
| HDAC1 | Q13547 | 0 | 37424.473 |
| HDAC2 | Q92769 | 144334.35 | 68178.375 |
| HDAC2 | Q92769-3 | 0 | 0 |
| HDAC4 | P56524 | 0 | 0 |
| HDAC6 | Q9UBN7 | 106387.99 | 0 |
| HDAC6 | Q9UBN7-2 | 0 | 0 |
| HDAC8 | Q9BY41 | 0 | 0 |
| HDDC2 | Q7Z4H3-2 | 0 | 0 |
| HDGF | P51858 | 615377.1 | 757065.3 |
| HDGF | P51858-2 | 0 | 0 |
| HDGFL2 | Q7Z4V5-2 | 759489.6 | 0 |
| HDGFL2 | Q7Z4V5-3 | 759489.6 | 0 |
| HDGFL3 | Q9Y3E1 | 924840.75 | 0 |
| HDHD2 | Q9H0R4 | 113482.95 | 0 |
| HDHD5 | Q9BXW7-2 | 158420.27 | 0 |
| HDLBP | Q00341 | 559388.514 | 728131.88 |
| HEATR1 | Q9H583 | 0 | 0 |
| HEATR5A | Q86XA9-2 | 0 | 0 |
| HEBP1 | Q9NRV9 | 67759.09 | 0 |
| HEBP2 | Q9Y5Z4 | 0 | 0 |
| HECTD1 | Q9ULT8 | 0 | 0 |
| HELLS | Q9NRZ9-2 | 0 | 0 |
| HELZ | P42694-2 | 0 | 0 |
| HEPHL1 | Q6MZM0 | 0 | 0 |
| HERC4 | Q5GLZ8-2 | 79261.06 | 0 |
| HEXA | P06865 | 0 | 0 |
| HEXB | P07686 | 0 | 0 |
| HEXIM1 | O94992 | 0 | 0 |
| HGH1 | Q9BTY7 | 0 | 0 |
| HGS | O14964-2 | 0 | 0 |
| HGS | O14964 | 0 | 0 |
| HHATL | Q9HCP6 | 0 | 0 |
| HIBADH | P31937 | 167535.72 | 0 |
| HIBCH | Q6NVY1 | 0 | 0 |
| HIBCH | Q6NVY1-2 | 0 | 0 |
| HIC1 | Q14526-2 | 0 | 45891.742 |
| HIF1AN | Q9NWT6 | 0 | 0 |
| HIGD1A | Q9Y241 | 0 | 0 |
| HIGD2A | Q9BW72 | 0 | 56819.633 |
| HIKESHI | Q53FT3 | 0 | 0 |

| Gene | ID | s4_44 | s4_45 |
| --- | --- | --- | --- |
| HINT1 | P49773 | 355611.78 | 1126934.9 |
| HINT2 | Q9BX68 | 278324.03 | 0 |
| HINT3 | Q9NQE9 | 0 | 0 |
| HIP1 | O00291-3 | 0 | 0 |
| HK1 | P19367 | 178257.254 | 78978.68 |
| HK2 | P52789 | 0 | 0 |
| HLA-A | P04439-2 | 0 | 0 |
| HLA-B | P01889 | 0 | 0 |
| HLA-DRA | P01903 | 0 | 0 |
| HM13 | Q8TCT9-5 | 0 | 54972.27 |
| HMBOX1 | Q6NT76-2 | 0 | 0 |
| HMBS | P08397-2 | 95176.625 | 0 |
| HMCN1 | Q96RW7-2 | 0 | 0 |
| HMCN2 | Q8NDA2-2 | 0 | 0 |
| HMCN2 | Q8NDA2 | 0 | 0 |
| HMG20A | Q9NP66 | 0 | 0 |
| HMG20B | Q9P0W2-2 | 0 | 0 |
| HMGA1 | P17096-3 | 0 | 0 |
| HMGA1 | P17096-2 | 0 | 0 |
| HMGA2 | P52926 | 0 | 0 |
| HMGA2 | P52926-2 | 0 | 0 |
| HMGB1 | P09429 | 188106.77 | 373594.12 |
| HMGB2 | P26583 | 347804.4 | 0 |
| HMGB3 | O15347 | 0 | 0 |
| HMGCL | P35914 | 202069.78 | 0 |
| HMGCS1 | Q01581 | 0 | 0 |
| HMGCS2 | P54868-2 | 0 | 0 |
| HMGN1 | P05114 | 0 | 0 |
| HMGN3 | Q15651 | 0 | 0 |
| HMGN5 | P82970 | 0 | 0 |
| HMGXB4 | Q9UGU5 | 0 | 0 |
| HMOX1 | P09601 | 0 | 0 |
| HMOX2 | P30519 | 119838.2 | 0 |
| HNMT | P50135 | 0 | 0 |
| HNRNPA0 | Q13151 | 1126349.1 | 2737859.55 |
| HNRNPA1 | P09651 | 2683285.2 | 4909182.5 |
| HNRNPA1 | P09651-2 | 2818639.48 | 5012879.805 |
| HNRNPA2B1 | P22626 | 5340536.28 | 6947207.31 |
| HNRNPA3 | P51991 | 1906603.216 | 2566711.614 |
| HNRNPA3 | P51991-2 | 1905038.71 | 2565191.77 |
| HNRNPAB | Q99729-2 | 783443.25 | 615451 |
| HNRNPC | P07910 | 1099071.936 | 3579908.066 |
| HNRNPC | P07910-2 | 1199479 | 2761678.29 |

| Gene | ID | s4_44 | s4_45 |
| --- | --- | --- | --- |
| HNRNPCL1 | O60812 | 0 | 0 |
| HNRNPD | Q14103-3 | 1357350.58 | 1310006.46 |
| HNRNPDL | O14979-2 | 609129.4 | 233566.81 |
| HNRNPDL | O14979 | 0 | 0 |
| HNRNPF | P52597 | 1500519.86 | 1309623.64 |
| HNRNPH1 | P31943 | 1579000.04 | 1748962.85 |
| HNRNPH2 | P55795 | 1662818.11 | 2628963.36 |
| HNRNPH3 | P31942 | 696290.69 | 611533.33 |
| HNRNPH3 | P31942-2 | 0 | 0 |
| HNRNPK | P61978-2 | 4528480.66 | 7192562.28 |
| HNRNPK | P61978-3 | 4438579.57 | 7188900.25 |
| HNRNPL | P14866 | 797144.23 | 1511776.738 |
| HNRNPLL | Q8WVV9-4 | 106512.516 | 0 |
| HNRNPM | P52272 | 1371795.8 | 2271334.9 |
| HNRNPM | P52272-2 | 58908.41 | 0 |
| HNRNPR | O43390 | 588544.565 | 1190221.96 |
| HNRNPR | O43390-2 | 618261.27 | 1016640.08 |
| HNRNPU | Q00839-2 | 3047087.8 | 2322900.5 |
| HNRNPU | Q00839 | 288759.9 | 280929.88 |
| HNRNPUL1 | Q9BUJ2-2 | 650379.273 | 54964.03 |
| HNRNPUL2 | Q1KMD3 | 621563.02 | 155356 |
| HOMER1 | Q86YM7-2 | 0 | 0 |
| HOMER3 | Q9NSC5-2 | 80446.94 | 41250.984 |
| HOOK3 | Q86VS8 | 0 | 0 |
| HOXA10 | P31260 | 0 | 0 |
| HOXA11 | P31270 | 0 | 0 |
| HOXA13 | P31271 | 0 | 0 |
| HOXC11 | O43248 | 0 | 0 |
| HOXD12 | P35452 | 0 | 0 |
| HOXD13 | P35453 | 0 | 0 |
| HOXD9 | P28356 | 0 | 0 |
| HP | P00738 | 0 | 0 |
| HP1BP3 | Q5SSJ5 | 149180.08 | 577393.9 |
| HPF1 | Q9NWY4 | 0 | 0 |
| HPGDS | O60760 | 0 | 0 |
| HPR | P00739-2 | 0 | 0 |
| HPRT1 | P00492 | 256922.22 | 379130.03 |
| HPSE2 | Q8WWQ2-3 | 0 | 0 |
| HPX | P02790 | 511302.25 | 461937.5 |
| HRC | P23327 | 380814.2 | 0 |
| HRG | P04196 | 0 | 0 |
| HRH2 | P25021-2 | 0 | 0 |
| HRNR | Q86YZ3 | 0 | 0 |

| Gene | ID | s4_44 | s4_45 |
|---|---|---|---|
| HS1BP3 | Q53T59 | 0 | 0 |
| HS2ST1 | Q7LGA3 | 0 | 0 |
| HSBP1 | O75506 | 45800.07 | 49243.38 |
| HSD17B10 | Q99714 | 822941.682 | 593283.057 |
| HSD17B11 | Q8NBQ5 | 0 | 0 |
| HSD17B12 | Q53GQ0 | 202497.53 | 227469.78 |
| HSD17B4 | P51659 | 188002.6 | 0 |
| HSD17B8 | Q92506 | 0 | 0 |
| HSD3B1 | P14060 | 0 | 0 |
| HSDL1 | Q3SXM5 | 0 | 0 |
| HSDL2 | Q6YN16 | 573313.1 | 615481.44 |
| HSDL2 | Q6YN16-2 | 0 | 0 |
| HSF1 | Q00613-2 | 0 | 0 |
| HSP90AA1 | P07900-2 | 1563859.64 | 2337112.953 |
| HSP90AA4P | Q58FG1 | 1111254.8 | 1156068 |
| HSP90AB1 | P08238 | 2582571.06 | 4549542.375 |
| HSP90AB3P | Q58FF7 | 2299117.5 | 3627754.5 |
| HSP90AB4P | Q58FF6 | 1060562 | 1809012.6 |
| HSP90B1 | P14625 | 3055098.57 | 3257409.8 |
| HSPA12A | O43301 | 0 | 0 |
| HSPA12B | Q96MM6 | 128061.82 | 0 |
| HSPA13 | P48723 | 0 | 0 |
| HSPA14 | Q0VDF9 | 111598.38 | 0 |
| HSPA1A | P0DMV8 | 1160592.9 | 1490653.41 |
| HSPA2 | P54652 | 287179.02 | 4263537.19 |
| HSPA4 | P34932 | 591964.94 | 718857.1 |
| HSPA4L | O95757 | 206687.38 | 456013.4 |
| HSPA5 | P11021 | 1617323.84 | 3324991.53 |
| HSPA6 | P17066 | 0 | 2209786.24 |
| HSPA8 | P11142 | 2072021.84 | 6064956.2 |
| HSPA9 | P38646 | 392669.146 | 823144.84 |
| HSPB1 | P04792 | 8417375.62 | 25215236.26 |
| HSPB11 | Q9Y547 | 131576.75 | 0 |
| HSPB2 | Q16082 | 5292627.92 | 2312498.75 |
| HSPB3 | Q12988 | 351417.88 | 0 |
| HSPB6 | O14558 | 6292650.4 | 2533232.93 |
| HSPB7 | Q9UBY9 | 1970614.4 | 2719980.7 |
| HSPB7 | Q9UBY9-2 | 0 | 0 |
| HSPB8 | Q9UJY1 | 0 | 0 |
| HSPBP1 | Q9NZL4 | 181639.98 | 0 |
| HSPD1 | P10809 | 1373250.016 | 2086420.54 |
| HSPE1 | P61604 | 253140.62 | 1407674.1 |
| HSPG2 | P98160 | 861681.08 | 708819.15 |

| Gene | ID | s4_44 | s4_45 |
| --- | --- | --- | --- |
| HSPH1 | Q92598-2 | 256878.45 | 0 |
| HTATSF1 | O43719 | 121977.445 | 0 |
| HTD2 | P86397 | 0 | 0 |
| HTR5A | P47898 | 0 | 0 |
| HTRA2 | O43464-2 | 0 | 0 |
| HTT | P42858 | 0 | 0 |
| HUS1 | O60921-2 | 0 | 0 |
| HUWE1 | Q7Z6Z7-2 | 203236.28 | 0 |
| HYI | Q5T013-3 | 0 | 0 |
| HYOU1 | Q9Y4L1 | 481137.16 | 745849.5 |
| HYPK | Q9NX55 | 0 | 0 |
| IAH1 | Q2TAA2-2 | 77781.65 | 0 |
| IARS1 | P41252 | 355028.78 | 0 |
| IARS2 | Q9NSE4 | 0 | 0 |
| IBA57 | Q5T440 | 0 | 0 |
| ICMT | O60725 | 0 | 0 |
| ID1 | P41134-2 | 0 | 0 |
| IDE | P14735 | 0 | 0 |
| IDH1 | O75874 | 346297.88 | 744746.25 |
| IDH2 | P48735 | 1433342.03 | 3364852.703 |
| IDH3A | P50213-2 | 223314.94 | 0 |
| IDH3B | O43837-2 | 0 | 0 |
| IDH3G | P51553 | 105897.55 | 0 |
| IDI1 | Q13907-2 | 0 | 0 |
| IDI2 | Q9BXS1 | 0 | 0 |
| IDUA | P35475-2 | 0 | 0 |
| IER3IP1 | Q9Y5U9 | 0 | 0 |
| IFI16 | Q16666-2 | 0 | 0 |
| IFIT1 | P09914-2 | 0 | 0 |
| IFIT5 | Q13325 | 96940.02 | 0 |
| IFITM1 | P13164 | 0 | 0 |
| IFT122 | Q9HBG6-3 | 0 | 0 |
| IFT122 | Q9HBG6-10 | 0 | 0 |
| IFT20 | Q8IY31-2 | 0 | 0 |
| IFT22 | Q9H7X7-2 | 0 | 0 |
| IFT27 | Q9BW83-2 | 0 | 0 |
| IFT57 | Q9NWB7 | 0 | 0 |
| IGBP1 | P78318 | 0 | 0 |
| IGDCC4 | Q8TDY8 | 0 | 0 |
| IGDCC4 | Q8TDY8-2 | 0 | 0 |
| IGF1R | P08069 | 0 | 0 |
| IGF2BP1 | Q9NZI8 | 0 | 756814.7 |
| IGF2BP2 | Q9Y6M1-1 | 235831.02 | 433378.12 |

| Gene | ID | s4_44 | s4_45 |
| --- | --- | --- | --- |
| IGF2BP3 | O00425 | 463910.62 | 67290.85 |
| IGF2R | P11717 | 371082.25 | 0 |
| IGFN1 | Q86VF2-5 | 0 | 0 |
| IGHA1 | P01876 | 98330.73 | 0 |
| IGHA2 | P01877 | 0 | 0 |
| IGHG1 | P01857 | 4121314.17 | 3666249.62 |
| IGHG2 | P01859 | 760691.3 | 1304018 |
| IGHG3 | P01860 | 1013613.44 | 1136899.2 |
| IGHG4 | P01861 | 1182629.2 | 549844.13 |
| IGHM | P01871 | 0 | 0 |
| IGHM | P01871-2 | 0 | 0 |
| IGHV1-18 | A0A0C4DH31 | 0 | 0 |
| IGHV1-24 | A0A0C4DH33 | 0 | 0 |
| IGHV1-46 | P01743 | 0 | 0 |
| IGHV1-69D | A0A0B4J2H0 | 0 | 0 |
| IGHV2-70D | A0A0C4DH43 | 0 | 0 |
| IGHV3-23 | P01764 | 0 | 0 |
| IGHV3-7 | P01780 | 0 | 0 |
| IGHV3-9 | P01782 | 0 | 0 |
| IGHV4-4 | A0A075B6R2 | 0 | 0 |
| IGHV4-61 | A0A0C4DH41 | 0 | 0 |
| IGHV5-10-1 | A0A0J9YXX1 | 0 | 0 |
| IGHV5-51 | A0A0C4DH38 | 0 | 0 |
| IGHV6-1 | A0A0B4J1U7 | 0 | 0 |
| IGKC | P01834 | 2079082.2 | 3551911.09 |
| IGKV1-27 | A0A075B6S5 | 0 | 0 |
| IGKV1-39 | P01597 | 0 | 0 |
| IGKV1-6 | A0A0C4DH72 | 0 | 0 |
| IGKV1D-13 | A0A0B4J2D9 | 0 | 0 |
| IGKV1D-33 | P01593 | 0 | 0 |
| IGKV2-40 | A0A087WW87 | 0 | 0 |
| IGKV2D-24 | A0A075B6R9 | 0 | 0 |
| IGKV3-20 | P01619 | 0 | 0 |
| IGKV3-7 | A0A075B6H7 | 0 | 0 |
| IGKV3D-11 | A0A0A0MRZ8 | 0 | 0 |
| IGKV3D-20 | A0A0C4DH25 | 0 | 0 |
| IGKV4-1 | P06312 | 0 | 0 |
| IGLC2 | P0DOY2 | 281202.53 | 0 |
| IGLC6 | P0CF74 | 0 | 0 |
| IGLL5 | B9A064 | 246232.19 | 0 |
| IGLON5 | A6NGN9 | 0 | 0 |
| IGLV1-40 | P01703 | 0 | 0 |
| IGLV1-47 | P01700 | 0 | 0 |

| Gene | ID | s4_44 | s4_45 |
| --- | --- | --- | --- |
| IGLV2-11 | P01706 | 0 | 0 |
| IGLV3-19 | P01714 | 0 | 0 |
| IGLV3-9 | A0A075B6K5 | 0 | 0 |
| IGLV6-57 | P01721 | 0 | 0 |
| IGSF1 | Q8N6C5-2 | 0 | 0 |
| IGSF22 | Q8N9C0-2 | 0 | 0 |
| IGSF3 | O75054-2 | 0 | 0 |
| IGSF8 | Q969P0-3 | 0 | 0 |
| IGSF8 | Q969P0-2 | 0 | 0 |
| IK | Q13123 | 187882.466 | 33580.664 |
| IKBIP | Q70UQ0-4 | 0 | 43513.08 |
| IKBIP | Q70UQ0-2 | 0 | 0 |
| IKBKG | Q9Y6K9-2 | 0 | 0 |
| IL17B | Q9UHF5 | 0 | 0 |
| IL1RN | P18510-2 | 0 | 0 |
| IL6ST | P40189-3 | 0 | 0 |
| ILF2 | Q12905 | 457279.52 | 641552.06 |
| ILF3 | Q12906 | 1007192.09 | 893509.68 |
| ILF3 | Q12906-7 | 78714.34 | 94603.38 |
| ILK | Q13418-2 | 0 | 0 |
| ILKAP | Q9H0C8 | 0 | 0 |
| ILVBL | A1L0T0 | 151608.32 | 31212.889 |
| IMMT | Q16891-2 | 323129.784 | 328040.862 |
| IMMT | Q16891-3 | 282015 | 306114.7 |
| IMMT | Q16891 | 42044.484 | 22143.424 |
| IMP3 | Q9NV31 | 0 | 0 |
| IMP4 | Q96G21 | 0 | 0 |
| IMPA1 | P29218-3 | 135880.94 | 0 |
| IMPA2 | O14732-2 | 0 | 0 |
| IMPACT | Q9P2X3 | 0 | 0 |
| IMPDH2 | P12268 | 251891.08 | 740376.2 |
| INA | Q16352 | 81925.04 | 96907.59 |
| INF2 | Q27J81-2 | 82689.234 | 0 |
| ING1 | Q9UK53-2 | 0 | 0 |
| ING3 | Q9NXR8 | 0 | 0 |
| INMT | O95050-2 | 0 | 0 |
| INO80B | Q9C086 | 0 | 0 |
| INPP1 | P49441 | 0 | 0 |
| INPP4A | Q96PE3-2 | 0 | 0 |
| INPP4B | O15327 | 110955.195 | 0 |
| INPP5A | Q14642 | 0 | 0 |
| INPPL1 | O15357 | 116181.543 | 42790.5 |
| INPPL1 | O15357-2 | 0 | 0 |

| Gene | ID | s4_44 | s4_45 |
| --- | --- | --- | --- |
| INTS1 | Q8N201 | 0 | 0 |
| INTS10 | Q9NVR2 | 0 | 0 |
| INTS11 | Q5TA45-2 | 0 | 0 |
| INTS12 | Q96CB8 | 0 | 0 |
| INTS2 | Q9H0H0 | 0 | 0 |
| INTS3 | Q68E01-2 | 0 | 0 |
| INTS4 | Q96HW7 | 0 | 0 |
| INTS4 | Q96HW7-3 | 0 | 0 |
| INTS5 | Q6P9B9 | 0 | 0 |
| INTS6 | Q9UL03-3 | 0 | 0 |
| INTS7 | Q9NVH2-2 | 0 | 0 |
| INTS8 | Q75QN2-2 | 0 | 0 |
| INTS9 | Q9NV88-2 | 0 | 0 |
| IPO11 | Q9UI26-2 | 0 | 0 |
| IPO4 | Q8TEX9-2 | 102832.55 | 0 |
| IPO5 | O00410 | 413755.642 | 564780.4 |
| IPO5 | O00410-3 | 59395.742 | 0 |
| IPO7 | O95373 | 180739.98 | 0 |
| IPO8 | O15397 | 0 | 0 |
| IPO8 | O15397-2 | 0 | 0 |
| IPO9 | Q96P70 | 335858.34 | 0 |
| IQCD | Q96DY2-2 | 0 | 0 |
| IQGAP1 | P46940 | 545425.96 | 409550.75 |
| IQGAP2 | Q13576 | 0 | 0 |
| IQGAP3 | Q86VI3 | 0 | 0 |
| IQSEC1 | Q6DN90-2 | 0 | 0 |
| IQSEC1 | Q6DN90-3 | 0 | 0 |
| IREB2 | P48200 | 0 | 0 |
| IRF2BP1 | Q8IU81 | 78151.91 | 75079.055 |
| IRF2BP2 | Q7Z5L9-2 | 0 | 0 |
| IRF2BPL | Q9H1B7 | 0 | 52793.05 |
| IRF3 | Q14653 | 0 | 0 |
| IRGQ | Q8WZA9 | 193270 | 0 |
| ISCA2 | Q86U28 | 0 | 0 |
| ISCU | Q9H1K1-2 | 0 | 0 |
| ISG15 | P05161 | 0 | 0 |
| ISLR | O14498 | 229982.69 | 0 |
| ISOC1 | Q96CN7 | 189545.53 | 0 |
| ISOC2 | Q96AB3 | 120596.16 | 0 |
| ISOC2 | Q96AB3-2 | 0 | 0 |
| IST1 | P53990 | 95617.91 | 0 |
| IST1 | P53990-2 | 0 | 0 |
| ISY1 | Q9ULR0-1 | 0 | 0 |

| Gene | ID | s4_44 | s4_45 |
| --- | --- | ---: | ---: |
| ISYNA1 | Q9NPH2-2 | 719435.7 | 875159.7 |
| ITCH | Q96J02-2 | 0 | 0 |
| ITGA1 | P56199 | 0 | 0 |
| ITGA10 | O75578 | 0 | 0 |
| ITGA2 | P17301 | 0 | 0 |
| ITGA2B | P08514-3 | 0 | 0 |
| ITGA4 | P13612 | 0 | 0 |
| ITGA5 | P08648 | 195900.39 | 0 |
| ITGA6 | P23229-2 | 274833.237 | 49281.797 |
| ITGA7 | Q13683-10 | 562381.366 | 87349.45 |
| ITGA7 | Q13683-3 | 222521.104 | 0 |
| ITGA7 | Q13683-7 | 562381.366 | 87349.45 |
| ITGA8 | P53708 | 0 | 0 |
| ITGA9 | Q13797 | 0 | 0 |
| ITGAM | P11215-2 | 0 | 0 |
| ITGAV | P06756-3 | 162815.6 | 0 |
| ITGAV | P06756-2 | 0 | 0 |
| ITGB1 | P05556 | 587855.1 | 547216.75 |
| ITGB1 | P05556-2 | 85224.25 | 85268.41 |
| ITGB1BP2 | Q9UKP3-2 | 177388.48 | 0 |
| ITGB2 | P05107 | 0 | 0 |
| ITGB3 | P05106-2 | 0 | 0 |
| ITGB3BP | Q13352-2 | 0 | 0 |
| ITGB5 | P18084 | 0 | 0 |
| ITGB7 | P26010 | 0 | 0 |
| ITIH1 | P19827 | 464796.004 | 439651.44 |
| ITIH2 | P19823 | 736191.2 | 1063983.87 |
| ITIH3 | Q06033-2 | 0 | 0 |
| ITIH4 | Q14624 | 0 | 0 |
| ITIH4 | Q14624-2 | 0 | 0 |
| ITIH5 | Q86UX2-2 | 85884.828 | 84047.038 |
| ITM2B | Q9Y287-2 | 0 | 0 |
| ITM2B | Q9Y287 | 0 | 0 |
| ITM2C | Q9NQX7-2 | 0 | 0 |
| ITPA | Q9BY32 | 187501.44 | 701280 |
| ITPA | Q9BY32-2 | 0 | 0 |
| ITPK1 | Q13572-2 | 0 | 0 |
| ITPKA | P23677 | 0 | 0 |
| ITPR1 | Q14643-2 | 0 | 0 |
| ITPR2 | Q14571 | 0 | 0 |
| ITPR3 | Q14573 | 0 | 0 |
| ITPRIP | Q8IWB1 | 0 | 0 |
| ITSN1 | Q15811-10 | 0 | 0 |

| Gene | ID | s4_44 | s4_45 |
|---|---|---|---|
| IVD | P26440 | 92042.31 | 0 |
| IVD | P26440-2 | 0 | 0 |
| IVL | P07476 | 0 | 0 |
| IWS1 | Q96ST2 | 0 | 0 |
| IWS1 | Q96ST2-2 | 0 | 0 |
| JAGN1 | Q8N5M9 | 0 | 0 |
| JAM3 | Q9BX67-2 | 143175.89 | 0 |
| JCAD | Q9P266 | 0 | 0 |
| JCHAIN | P01591 | 0 | 0 |
| JMJD6 | Q6NYC1-2 | 0 | 0 |
| JPH1 | Q9HDC5 | 0 | 0 |
| JPH2 | Q9BR39 | 204742.696 | 49322.902 |
| JPT1 | Q9UK76 | 0 | 0 |
| JPT2 | Q9H910-3 | 0 | 0 |
| JSRP1 | Q96MG2 | 192649.228 | 60566.734 |
| JUN | P05412 | 0 | 0 |
| JUND | P17535 | 0 | 0 |
| JUP | P14923 | 212803.79 | 73924.6 |
| KANK1 | Q14678-2 | 0 | 0 |
| KANK2 | Q63ZY3-2 | 0 | 0 |
| KANK2 | Q63ZY3-3 | 94506.45 | 76851.75 |
| KANK4 | Q5T7N3 | 0 | 0 |
| KANSL1 | Q7Z3B3 | 0 | 0 |
| KARS1 | Q15046 | 280294.56 | 243979.72 |
| KARS1 | Q15046-2 | 0 | 0 |
| KAT7 | O95251-5 | 0 | 0 |
| KAT7 | O95251-2 | 0 | 0 |
| KAT8 | Q9H7Z6-2 | 0 | 0 |
| KBTBD11 | O94819 | 0 | 0 |
| KCMF1 | Q9P0J7 | 39708.973 | 0 |
| KCNIP3 | Q9Y2W7-2 | 0 | 0 |
| KCNJ11 | Q14654-2 | 0 | 0 |
| KCNMA1 | Q12791-2 | 0 | 0 |
| KCNQ1 | P51787-2 | 0 | 0 |
| KCT2 | Q8NC54 | 0 | 0 |
| KCTD1 | Q719H9 | 0 | 0 |
| KCTD12 | Q96CX2 | 1430802.84 | 1646818.38 |
| KCTD15 | Q96SI1 | 0 | 0 |
| KDELR1 | P24390 | 266947.035 | 127716.8 |
| KDELR1 | P24390-2 | 0 | 0 |
| KDELR2 | P33947 | 0 | 0 |
| KDM1A | O60341-2 | 0 | 0 |
| KDM1A | O60341 | 52992.125 | 57671.4 |

| Gene | ID | s4_44 | s4_45 |
| --- | --- | --- | --- |
| KDM3B | Q7LBC6 | 0 | 0 |
| KDSR | Q06136 | 0 | 0 |
| KERA | O60938 | 368031.58 | 441989.9 |
| KHDRBS1 | Q07666 | 415434.784 | 123606.39 |
| KHDRBS3 | O75525-2 | 0 | 0 |
| KHNYN | O15037 | 0 | 0 |
| KHSRP | Q92945 | 204936.06 | 480692.72 |
| KIAA0100 | Q14667-2 | 0 | 0 |
| KIAA1217 | Q5T5P2-10 | 0 | 0 |
| KIAA1671 | Q9BY89 | 0 | 0 |
| KIAA2013 | Q8IYS2-2 | 0 | 0 |
| KIDINS220 | Q9ULH0-3 | 0 | 0 |
| KIF11 | P52732 | 0 | 0 |
| KIF15 | Q9NS87-4 | 0 | 0 |
| KIF1B | O60333-2 | 0 | 0 |
| KIF20A | O95235 | 0 | 0 |
| KIF20A | O95235-2 | 0 | 0 |
| KIF20B | Q96Q89-3 | 0 | 0 |
| KIF20B | Q96Q89-2 | 0 | 0 |
| KIF23 | Q02241-2 | 0 | 0 |
| KIF2A | O00139-1 | 0 | 0 |
| KIF3B | O15066 | 0 | 0 |
| KIF4A | O95239 | 0 | 0 |
| KIF5B | P33176 | 423127.22 | 515846.08 |
| KIF5C | O60282 | 336946.7 | 651369.4 |
| KIFBP | Q96EK5 | 0 | 0 |
| KIN | O60870-2 | 0 | 0 |
| KIRREL1 | Q96J84-2 | 0 | 0 |
| KLC1 | Q07866-10 | 166716.97 | 423391.8 |
| KLC1 | Q07866-3 | 166742.17 | 423405.16 |
| KLC1 | Q07866-6 | 166742.17 | 423405.16 |
| KLC4 | Q9NSK0-3 | 0 | 0 |
| KLHDC8B | Q8IXV7 | 0 | 0 |
| KLHL31 | Q9H511 | 103772.01 | 0 |
| KLHL40 | Q2TBA0 | 787904.736 | 406787.384 |
| KLHL41 | O60662-2 | 2348875.8 | 1280247.5 |
| KLHL41 | O60662 | 708116.06 | 551740.86 |
| KMT2A | Q03164-2 | 0 | 0 |
| KMT2C | Q8NEZ4-2 | 0 | 0 |
| KNG1 | P01042-2 | 0 | 0 |
| KNOP1 | Q1ED39 | 0 | 0 |
| KNTC1 | P50748 | 0 | 0 |
| KPNA1 | P52294 | 201642.1 | 0 |

| Gene | ID | s4_44 | s4_45 |
|---|---|---|---|
| KPNA2 | P52292 | 0 | 0 |
| KPNA3 | O00505 | 215756.97 | 0 |
| KPNA4 | O00629 | 596704.56 | 0 |
| KPNA6 | O60684 | 174627.5 | 0 |
| KPNB1 | Q14974 | 474243.4 | 505424 |
| KPNB1 | Q14974-2 | 0 | 0 |
| KPRP | Q5T749 | 0 | 0 |
| KPTN | Q9Y664 | 0 | 0 |
| KRAS | P01116-2 | 294237.53 | 0 |
| KRI1 | Q8N9T8 | 0 | 0 |
| KRR1 | Q13601-2 | 0 | 0 |
| KRT1 | P04264 | 5042606.16 | 6510772.5 |
| KRT10 | P13645 | 2489015.88 | 2636272.72 |
| KRT13 | P13646-3 | 0 | 0 |
| KRT13 | P13646 | 39413.12 | 39158.72 |
| KRT14 | P02533 | 441498.376 | 330830.027 |
| KRT15 | O77727 | 0 | 0 |
| KRT15 | P19012 | 0 | 0 |
| KRT16 | P08779 | 236591.55 | 236361.08 |
| KRT17 | Q04695 | 143439.483 | 0 |
| KRT18 | P05783 | 0 | 97695.08 |
| KRT19 | P08727 | 75944.04 | 218567.19 |
| KRT2 | P35908 | 2584972.09 | 2499864.85 |
| KRT23 | Q9C075-2 | 0 | 0 |
| KRT23 | Q9C075 | 0 | 0 |
| KRT3 | P12035 | 1338296.2 | 0 |
| KRT31 | Q15323 | 0 | 549445.94 |
| KRT32 | Q14532 | 0 | 0 |
| KRT33A | O76009 | 0 | 0 |
| KRT33B | Q14525 | 0 | 0 |
| KRT34 | O76011 | 0 | 0 |
| KRT35 | Q92764 | 0 | 0 |
| KRT36 | O76013 | 0 | 0 |
| KRT4 | P19013 | 0 | 0 |
| KRT5 | P13647 | 1639613.03 | 2155614.13 |
| KRT6A | P02538 | 1600510.99 | 2150397.29 |
| KRT6B | P04259 | 1737158.65 | 2172725.81 |
| KRT6C | P48668 | 1497407.88 | 2039404.98 |
| KRT7 | P08729 | 222243.5 | 412378.34 |
| KRT71 | Q3SY84 | 0 | 0 |
| KRT72 | Q14CN4-2 | 0 | 0 |
| KRT73 | Q86Y46 | 0 | 0 |
| KRT76 | Q01546 | 1332715.8 | 0 |

| Gene | ID | s4_44 | s4_45 |
| --- | --- | ---: | ---: |
| KRT77 | Q7Z794 | 0 | 0 |
| KRT78 | Q8N1N4 | 0 | 0 |
| KRT79 | Q5XKE5 | 1916641.4 | 1478640 |
| KRT8 | P05787-2 | 224635.78 | 393831.12 |
| KRT80 | Q6KB66-2 | 0 | 0 |
| KRT81 | Q14533 | 0 | 0 |
| KRT82 | Q9NSB4 | 0 | 0 |
| KRT83 | P78385 | 0 | 0 |
| KRT84 | Q9NSB2 | 0 | 0 |
| KRT85 | P78386 | 0 | 0 |
| KRT86 | O43790 | 0 | 0 |
| KRT9 | P35527 | 2768037.34 | 2485794.9 |
| KRTCAP2 | Q8N6L1-2 | 0 | 0 |
| KTN1 | Q86UP2-2 | 247978.845 | 412484.736 |
| KYAT3 | Q6YP21-3 | 0 | 0 |
| L1CAM | P32004-2 | 0 | 0 |
| L1TD1 | Q5T7N2 | 0 | 0 |
| L2HGDH | Q9H9P8 | 0 | 0 |
| L3HYPDH | Q96EM0 | 82286.07 | 0 |
| L3MBTL3 | Q96JM7-2 | 0 | 0 |
| LACTB | P83111 | 0 | 0 |
| LACTB | P83111-2 | 0 | 0 |
| LACTB2 | Q53H82 | 0 | 0 |
| LAMA1 | P25391 | 45244.188 | 54304.5 |
| LAMA2 | P24043 | 269009.295 | 168281.596 |
| LAMA4 | Q16363-2 | 472950.34 | 249450.3 |
| LAMA5 | O15230 | 164584.5 | 119935.3 |
| LAMB1 | P07942 | 765598.11 | 911852.96 |
| LAMB2 | P55268 | 136301.76 | 144356.155 |
| LAMC1 | P11047 | 646732.52 | 759609.834 |
| LAMP1 | P11279 | 293077.25 | 0 |
| LAMP1 | P11279-2 | 0 | 0 |
| LAMP2 | P13473-2 | 552273.9 | 306687.333 |
| LAMTOR1 | Q6IAA8 | 0 | 0 |
| LAMTOR2 | Q9Y2Q5 | 171399.64 | 0 |
| LAMTOR2 | Q9Y2Q5-2 | 0 | 0 |
| LAMTOR3 | Q9UHA4 | 0 | 0 |
| LAMTOR4 | Q0VGL1 | 0 | 0 |
| LAMTOR5 | O43504 | 0 | 0 |
| LANCL1 | O43813 | 687894.4 | 0 |
| LANCL2 | Q9NS86 | 124609.89 | 0 |
| LAP3 | P28838-2 | 200711.98 | 326091.1 |
| LAP3 | P28838 | 0 | 0 |

| Gene | ID | s4_44 | s4_45 |
| --- | --- | --- | --- |
| LARP1 | Q6PKG0 | 119052.8 | 51514.406 |
| LARP4 | Q71RC2-4 | 0 | 0 |
| LARP4B | Q92615 | 0 | 0 |
| LARP6 | Q9BRS8-2 | 0 | 0 |
| LARP7 | Q4G0J3-3 | 0 | 0 |
| LARS1 | Q9P2J5 | 198954.88 | 363497.72 |
| LARS1 | Q9P2J5-2 | 0 | 0 |
| LAS1L | Q9Y4W2-2 | 0 | 0 |
| LASP1 | Q14847 | 94356.51 | 0 |
| LBH | Q53QV2 | 0 | 0 |
| LBR | Q14739 | 0 | 84391.36 |
| LCMT1 | Q9UIC8-2 | 0 | 0 |
| LCN1 | P31025 | 0 | 0 |
| LCN2 | P80188 | 0 | 0 |
| LCP1 | P13796 | 280909.47 | 0 |
| LDAH | Q9H6V9-2 | 0 | 0 |
| LDB1 | Q86U70-2 | 0 | 0 |
| LDB3 | O75112-2 | 3020509.055 | 3103179.22 |
| LDB3 | O75112-6 | 2595801.75 | 2799892.64 |
| LDB3 | O75112-4 | 100861.27 | 71487.805 |
| LDHA | P00338 | 942362.29 | 1806123.9 |
| LDHB | P07195 | 1678082.012 | 3422215.2 |
| LDHD | Q86WU2-2 | 0 | 0 |
| LEF1 | Q9UJU2-5 | 0 | 0 |
| LEMD2 | Q8NC56 | 0 | 56485.66 |
| LEMD3 | Q9Y2U8 | 49864.836 | 50463.605 |
| LENG8 | Q96PV6 | 0 | 0 |
| LEO1 | Q8WVC0-2 | 0 | 0 |
| LETM1 | O95202 | 0 | 0 |
| LGALS1 | P09382 | 7648185.91 | 22329186.76 |
| LGALS3 | P17931 | 0 | 0 |
| LGALS3BP | Q08380 | 0 | 0 |
| LGALS7 | P47929 | 0 | 0 |
| LGALS9 | O00182-2 | 0 | 0 |
| LGALSL | Q3ZCW2 | 0 | 0 |
| LGMN | Q99538-2 | 0 | 0 |
| LGR4 | Q9BXB1-2 | 0 | 0 |
| LHPP | Q9H008 | 115032.65 | 0 |
| LHPP | Q9H008-2 | 0 | 0 |
| LHX9 | Q9NQ69-2 | 0 | 0 |
| LIG1 | P18858-2 | 0 | 0 |
| LIG3 | P49916-3 | 0 | 0 |
| LIMA1 | Q9UHB6-2 | 176010.88 | 0 |

| Gene | ID | s4_44 | s4_45 |
| --- | --- | --- | --- |
| LIMCH1 | Q9UPQ0-10 | 33548.777 | 36652.645 |
| LIMCH1 | Q9UPQ0-3 | 0 | 0 |
| LIMD1 | Q9UGP4 | 0 | 0 |
| LIMD2 | Q9BT23 | 0 | 0 |
| LIMS1 | P48059-2 | 276657.62 | 0 |
| LIN7C | Q9NUP9 | 0 | 0 |
| LINC01465 | Q8N7H1 | 0 | 0 |
| LINC02876 | F2Z3M2 | 0 | 0 |
| LIPE | Q05469-2 | 0 | 0 |
| LLGL1 | Q15334 | 0 | 0 |
| LMAN1 | P49257 | 149625.725 | 471686.236 |
| LMAN2 | Q12907 | 473868.75 | 89066.97 |
| LMAN2L | Q9H0V9-2 | 144505.79 | 0 |
| LMCD1 | Q9NZU5 | 255349.08 | 858751.6 |
| LMCD1 | Q9NZU5-2 | 0 | 0 |
| LMF1 | Q96S06-2 | 0 | 0 |
| LMF2 | Q9BU23-2 | 0 | 0 |
| LMNA | P02545 | 977405.555 | 1757544 |
| LMNA | P02545-2 | 900269.19 | 1690410.56 |
| LMNB1 | P20700 | 899627.613 | 971665.94 |
| LMNB2 | Q03252 | 548656.32 | 535134.1 |
| LMO4 | P61968 | 0 | 0 |
| LMO7 | Q8WWI1-2 | 52437.27 | 0 |
| LMO7 | Q8WWI1 | 100063.164 | 120484.52 |
| LMOD1 | P29536-2 | 0 | 0 |
| LMOD2 | Q6P5Q4 | 112267.734 | 0 |
| LMOD3 | Q0VAK6 | 213410.58 | 0 |
| LMX1B | O60663-2 | 0 | 0 |
| LNPEP | Q9UIQ6 | 0 | 0 |
| LNPEP | Q9UIQ6-2 | 0 | 0 |
| LNPK | Q9C0E8-2 | 0 | 0 |
| LONP1 | P36776-2 | 214572.34 | 0 |
| LONRF1 | Q17RB8-2 | 0 | 0 |
| LOX | P28300 | 64379.656 | 91871.32 |
| LOXL1 | Q08397 | 0 | 0 |
| LOXL2 | Q9Y4K0 | 0 | 41422.117 |
| LOXL3 | P58215 | 0 | 0 |
| LOXL4 | Q96JB6 | 0 | 0 |
| LPCAT1 | Q8NF37 | 0 | 0 |
| LPCAT2 | Q7L5N7-2 | 67385.54 | 0 |
| LPCAT2 | Q7L5N7 | 0 | 0 |
| LPCAT3 | Q6P1A2-2 | 0 | 0 |
| LPCAT3 | Q6P1A2 | 0 | 0 |

| Gene | ID | s4_44 | s4_45 |
| --- | --- | --- | --- |
| LPGAT1 | Q92604 | 0 | 0 |
| LPP | Q93052 | 122090.945 | 0 |
| LRBA | P50851-2 | 0 | 0 |
| LRG1 | P02750 | 0 | 0 |
| LRIG1 | Q96JA1-2 | 0 | 0 |
| LRP1 | Q07954 | 412940.31 | 573656.98 |
| LRPAP1 | P30533 | 0 | 318515.38 |
| LRPPRC | P42704 | 222386.69 | 0 |
| LRRC17 | Q8N6Y2-2 | 0 | 0 |
| LRRC2 | Q9BYS8 | 0 | 0 |
| LRRC20 | Q8TCA0 | 0 | 0 |
| LRRC39 | Q96DD0-2 | 0 | 0 |
| LRRC40 | Q9H9A6 | 155573.88 | 0 |
| LRRC41 | Q15345-3 | 0 | 0 |
| LRRC47 | Q8N1G4 | 170412.31 | 686473.6 |
| LRRC4B | Q9NT99 | 0 | 0 |
| LRRC57 | Q8N9N7 | 0 | 0 |
| LRRC59 | Q96AG4 | 481564.97 | 722724.2 |
| LRRC75B | Q2VPJ9-2 | 0 | 0 |
| LRRC8D | Q7L1W4 | 0 | 0 |
| LRRFIP1 | Q32MZ4-2 | 163316.72 | 0 |
| LRRFIP1 | Q32MZ4-4 | 163316.72 | 0 |
| LRRFIP2 | Q9Y608-2 | 0 | 0 |
| LRRN1 | Q6UXK5 | 0 | 0 |
| LRRN4CL | Q8ND94 | 0 | 0 |
| LRSAM1 | Q6UWE0-3 | 0 | 0 |
| LRWD1 | Q9UFC0 | 0 | 0 |
| LSAMP | Q13449 | 0 | 0 |
| LSM1 | O15116 | 0 | 0 |
| LSM12 | Q3MHD2-2 | 84977.74 | 112474.16 |
| LSM14A | Q8ND56-2 | 0 | 0 |
| LSM14B | Q9BX40 | 139775.45 | 0 |
| LSM14B | Q9BX40-2 | 139775.45 | 0 |
| LSM2 | Q9Y333 | 565322.1 | 0 |
| LSM3 | P62310 | 0 | 0 |
| LSM4 | Q9Y4Z0 | 126542.72 | 0 |
| LSM5 | Q9Y4Y9 | 871639.06 | 0 |
| LSM6 | P62312 | 0 | 0 |
| LSM7 | Q9UK45 | 177502.78 | 0 |
| LSM8 | O95777 | 471222.03 | 275559.9 |
| LSP1 | P33241-2 | 0 | 0 |
| LSS | P48449-3 | 0 | 0 |
| LSS | P48449-2 | 0 | 0 |

| Gene | ID | s4_44 | s4_45 |
| --- | --- | --- | --- |
| LTA4H | P09960 | 357322.47 | 275450.03 |
| LTA4H | P09960-2 | 0 | 0 |
| LTBP1 | Q14766-2 | 0 | 0 |
| LTBP1 | Q14766-4 | 0 | 0 |
| LTBP1 | Q14766 | 0 | 0 |
| LTBP2 | Q14767 | 0 | 0 |
| LTBP3 | Q9NS15-2 | 0 | 0 |
| LTBP4 | Q8N2S1-2 | 0 | 0 |
| LTF | P02788 | 0 | 0 |
| LTN1 | O94822-3 | 0 | 0 |
| LTV1 | Q96GA3 | 0 | 0 |
| LUC7L | Q9NQ29-2 | 0 | 0 |
| LUC7L2 | Q9Y383 | 0 | 0 |
| LUC7L3 | O95232 | 0 | 0 |
| LUM | P51884 | 3286698.64 | 2847125.093 |
| LUZP1 | Q86V48-2 | 0 | 0 |
| LXN | Q9BS40 | 76226.58 | 0 |
| LYAR | Q9NX58 | 0 | 0 |
| LYPLA1 | O75608-2 | 145347.14 | 0 |
| LYPLA2 | O95372 | 105234.78 | 0 |
| LYPLAL1 | Q5VWZ2-2 | 0 | 0 |
| LYRM7 | Q5U5X0 | 0 | 0 |
| LYVE1 | Q9Y5Y7 | 0 | 0 |
| LYZ | P61626 | 0 | 0 |
| LZIC | Q8WZA0-2 | 390360.22 | 698640.4 |
| LZTFL1 | Q9NQ48 | 0 | 0 |
| LZTFL1 | Q9NQ48-2 | 0 | 0 |
| M6PR | P20645 | 0 | 0 |
| MAB21L2 | Q9Y586 | 0 | 0 |
| MACF1 | Q9UPN3 | 226605.724 | 85000.254 |
| MACF1 | Q9UPN3-3 | 131051.16 | 0 |
| MACROD1 | Q9BQ69 | 478102.62 | 605995.7 |
| MACROH2A1 | O75367-2 | 622299.5 | 841523 |
| MACROH2A2 | Q9P0M6 | 460709.06 | 0 |
| MAD1L1 | Q9Y6D9 | 0 | 0 |
| MAD1L1 | Q9Y6D9-3 | 0 | 0 |
| MAD2L1 | Q13257 | 0 | 0 |
| MAF1 | Q9H063 | 0 | 0 |
| MAGED1 | Q9Y5V3-2 | 0 | 0 |
| MAGED2 | Q9UNF1 | 110929.84 | 0 |
| MAGED2 | Q9UNF1-2 | 0 | 22158.414 |
| MAGI2 | Q86UL8-2 | 0 | 0 |
| MAGOH | P61326-2 | 0 | 0 |

| Gene | ID | s4_44 | s4_45 |
| --- | --- | --- | --- |
| MAGOH | P61326 | 0 | 0 |
| MAGOHB | Q96A72 | 180454.03 | 0 |
| MAGT1 | Q9H0U3 | 0 | 0 |
| MAIP1 | Q8WWC4 | 0 | 0 |
| MAK16 | Q9BXY0 | 0 | 0 |
| MAN1A1 | P33908 | 0 | 0 |
| MAN1A2 | O60476 | 0 | 0 |
| MAN1B1 | Q9UKM7 | 0 | 0 |
| MAN2A1 | Q16706 | 0 | 0 |
| MAN2B1 | O00754-2 | 98559.12 | 0 |
| MAN2C1 | Q9NTJ4-2 | 0 | 0 |
| MANF | P55145 | 0 | 0 |
| MAOA | P21397 | 0 | 0 |
| MAOB | P27338 | 0 | 0 |
| MAP1A | P78559 | 470551.83 | 84647.18 |
| MAP1B | P46821 | 643427.33 | 666764.164 |
| MAP1LC3A | Q9H492-2 | 0 | 0 |
| MAP1LC3B2 | A6NCE7 | 0 | 0 |
| MAP1S | Q66K74-2 | 244745.2 | 0 |
| MAP2 | P11137-3 | 0 | 0 |
| MAP2K1 | Q02750 | 1172534.6 | 0 |
| MAP2K1 | Q02750-2 | 0 | 0 |
| MAP2K2 | P36507 | 258998.6 | 0 |
| MAP2K3 | P46734-2 | 101396.65 | 0 |
| MAP2K4 | P45985 | 158161.44 | 0 |
| MAP2K6 | P52564 | 125632.38 | 0 |
| MAP2K6 | P52564-2 | 0 | 0 |
| MAP3K20 | Q9NYL2-2 | 180389.5 | 0 |
| MAP3K5 | Q99683-2 | 0 | 0 |
| MAP3K7 | O43318-2 | 0 | 0 |
| MAP4 | P27816 | 615585.44 | 613657.16 |
| MAP4 | P27816-4 | 560854.59 | 630829.693 |
| MAP4 | P27816-5 | 300983.72 | 354358.6 |
| MAP4 | P27816-6 | 0 | 0 |
| MAP4K4 | O95819-6 | 0 | 0 |
| MAP4K4 | O95819-3 | 87583.96 | 81985.4 |
| MAP4K4 | O95819-4 | 0 | 0 |
| MAP4K5 | Q9Y4K4 | 0 | 0 |
| MAP7D1 | Q3KQU3 | 0 | 0 |
| MAP7D1 | Q3KQU3-2 | 0 | 58384.21 |
| MAPK1 | P28482 | 334355.5 | 253787.17 |
| MAPK1 | P28482-2 | 0 | 0 |
| MAPK12 | P53778-2 | 0 | 0 |

| Gene | ID | s4_44 | s4_45 |
| --- | --- | --- | --- |
| MAPK14 | Q16539 | 144065.86 | 0 |
| MAPK1IP1L | Q8NDC0 | 0 | 0 |
| MAPK3 | P27361-3 | 325205.38 | 0 |
| MAPK3 | P27361-2 | 0 | 0 |
| MAPK7 | Q13164-2 | 0 | 0 |
| MAPK8 | P45983-2 | 0 | 0 |
| MAPK8IP3 | Q9UPT6 | 0 | 0 |
| MAPK9 | P45984-5 | 0 | 0 |
| MAPKAP1 | Q9BPZ7-2 | 0 | 0 |
| MAPKAPK2 | P49137-2 | 0 | 0 |
| MAPKAPK3 | Q16644 | 0 | 0 |
| MAPRE1 | Q15691 | 714824.3 | 861711.75 |
| MAPRE2 | Q15555 | 0 | 0 |
| MAPRE2 | Q15555-3 | 0 | 0 |
| MAPRE3 | Q9UPY8 | 0 | 0 |
| MAPT | P10636 | 0 | 0 |
| MARCHF5 | Q9NX47 | 0 | 0 |
| MARCKS | P29966 | 54267.184 | 0 |
| MARCKSL1 | P49006 | 0 | 0 |
| MARK2 | Q7KZI7-13 | 0 | 0 |
| MARK3 | P27448-2 | 0 | 0 |
| MARS1 | P56192 | 202807.89 | 0 |
| MAT2A | P31153 | 177146.62 | 0 |
| MAT2A | P31153-2 | 0 | 0 |
| MAT2B | Q9NZL9 | 0 | 0 |
| MAT2B | Q9NZL9-2 | 0 | 0 |
| MATN1 | P21941 | 0 | 0 |
| MATN2 | O00339-3 | 117351.21 | 113948.72 |
| MATN3 | O15232 | 0 | 0 |
| MATN4 | O95460-2 | 0 | 0 |
| MATR3 | P43243 | 820492.394 | 1529336.96 |
| MAU2 | Q9Y6X3 | 0 | 0 |
| MAVS | Q7Z434-4 | 0 | 0 |
| MAVS | Q7Z434 | 0 | 0 |
| MAX | P61244-2 | 0 | 0 |
| MAZ | P56270-2 | 0 | 0 |
| MB | P02144 | 841276.3 | 4013380.612 |
| MB | P68082 | 0 | 0 |
| MBD1 | Q9UIS9-10 | 0 | 0 |
| MBD3 | O95983-2 | 0 | 0 |
| MBLAC2 | Q68D91-2 | 0 | 0 |
| MBNL1 | Q9NR56 | 84100.252 | 27245.527 |
| MBNL1 | Q9NR56-2 | 75453.347 | 26137.053 |

| Gene | ID | s4_44 | s4_45 |
| --- | --- | --- | --- |
| MBNL2 | Q5VZF2-2 | 0 | 0 |
| MBOAT7 | Q96N66-3 | 0 | 0 |
| MBTD1 | Q05BQ5-3 | 0 | 0 |
| MCAM | P43121 | 534392 | 445767.75 |
| MCAT | Q8IVS2 | 0 | 0 |
| MCCC1 | Q96RQ3 | 0 | 0 |
| MCCC2 | Q9HCC0-2 | 0 | 0 |
| MCEE | Q96PE7 | 0 | 0 |
| MCFD2 | Q8NI22-2 | 0 | 0 |
| MCM2 | P49736 | 240666.48 | 0 |
| MCM3 | P25205-2 | 205385.22 | 0 |
| MCM3AP | O60318-2 | 0 | 0 |
| MCM4 | P33991 | 206521.78 | 0 |
| MCM5 | P33992 | 0 | 0 |
| MCM6 | Q14566 | 89900.49 | 0 |
| MCM7 | P33993 | 146223.66 | 0 |
| MCMBP | Q9BTE3-2 | 0 | 0 |
| MCRIP1 | C9JLW8 | 0 | 0 |
| MCTS1 | Q9ULC4-3 | 121348.73 | 0 |
| MCTS1 | Q9ULC4-2 | 0 | 0 |
| MCU | Q8NE86-3 | 234286.001 | 122035.99 |
| MDC1 | Q14676-2 | 0 | 0 |
| MDH1 | P40925-3 | 1113250.8 | 1615232.8 |
| MDH1B | Q5I0G3-2 | 0 | 0 |
| MDH2 | P40926 | 3255931.816 | 7761201.137 |
| MDK | P21741 | 0 | 0 |
| MDN1 | Q9NU22 | 0 | 0 |
| MDP1 | Q86V88 | 0 | 0 |
| ME1 | P48163 | 0 | 0 |
| ME1 | P48163-2 | 0 | 0 |
| ME2 | P23368 | 127844.664 | 0 |
| ME2 | P23368-2 | 0 | 0 |
| ME3 | Q16798 | 0 | 0 |
| MEAF6 | Q9HAF1-2 | 0 | 0 |
| MEAK7 | Q6P9B6 | 0 | 0 |
| MECOM | Q03112-3 | 0 | 0 |
| MECOM | Q03112-1 | 0 | 0 |
| MECP2 | P51608-2 | 0 | 0 |
| MECR | Q9BV79-2 | 0 | 0 |
| MED1 | Q15648 | 0 | 0 |
| MED10 | Q9BTT4 | 0 | 0 |
| MED11 | Q9P086 | 0 | 0 |
| MED14 | O60244 | 0 | 0 |

| Gene | ID | s4_44 | s4_45 |
| --- | --- | --- | --- |
| MED16 | Q9Y2X0-2 | 0 | 0 |
| MED17 | Q9NVC6 | 0 | 0 |
| MED19 | A0JLT2-2 | 0 | 0 |
| MED20 | Q9H944-2 | 0 | 0 |
| MED22 | Q15528-2 | 0 | 0 |
| MED23 | Q9ULK4-3 | 0 | 0 |
| MED24 | O75448-2 | 0 | 0 |
| MED28 | Q9H204 | 0 | 0 |
| MED4 | Q9NPJ6 | 139056.096 | 0 |
| MED4 | Q9NPJ6-2 | 0 | 0 |
| MED8 | Q96G25-2 | 0 | 0 |
| MEF2A | Q02078-2 | 0 | 0 |
| MEGF6 | O75095-2 | 0 | 0 |
| MEIS1 | O00470 | 0 | 0 |
| MELTF | P08582 | 0 | 0 |
| MEMO1 | Q9Y316-2 | 83885.42 | 0 |
| MEOX2 | P50222 | 0 | 0 |
| MEPCE | Q7L2J0 | 0 | 0 |
| MESD | Q14696 | 158662.56 | 0 |
| MEST | Q5EB52-2 | 1108475.52 | 69466.88 |
| METAP1 | P53582 | 178369.02 | 0 |
| METAP2 | P50579 | 377000.62 | 386868.78 |
| METAP2 | P50579-2 | 0 | 0 |
| METTL1 | Q9UBP6 | 0 | 0 |
| METTL1 | Q9UBP6-2 | 0 | 0 |
| METTL14 | Q9HCE5 | 0 | 0 |
| METTL15 | A6NJ78-2 | 0 | 0 |
| METTL16 | Q86W50 | 0 | 0 |
| METTL16 | Q86W50-2 | 0 | 0 |
| METTL26 | Q96S19 | 0 | 0 |
| METTL2B | Q6P1Q9-2 | 0 | 0 |
| METTL3 | Q86U44 | 0 | 0 |
| METTL7A | Q9H8H3 | 206945.78 | 644451.9 |
| MEX3A | A1L020 | 0 | 0 |
| MEX3B | Q6ZN04 | 0 | 0 |
| MEX3D | Q86XN8-2 | 0 | 0 |
| MFAP1 | P55081 | 0 | 0 |
| MFAP2 | P55001-2 | 28369.605 | 31878.596 |
| MFAP4 | P55083-2 | 72054.72 | 94206.836 |
| MFAP5 | Q13361-2 | 0 | 0 |
| MFF | Q9GZY8-2 | 0 | 0 |
| MFF | Q9GZY8 | 54450.33 | 73790.32 |
| MFGE8 | Q08431-3 | 0 | 0 |

| Gene | ID | s4_44 | s4_45 |
| --- | --- | --- | --- |
| MFGE8 | Q08431 | 0 | 0 |
| MFN1 | Q8IWA4 | 0 | 0 |
| MFN2 | O95140-2 | 0 | 0 |
| MFN2 | O95140 | 0 | 0 |
| MFSD10 | Q14728 | 0 | 0 |
| MGA | Q8IWI9-3 | 0 | 0 |
| MGAT1 | P26572 | 0 | 0 |
| MGAT2 | Q10469 | 0 | 0 |
| MGLL | Q99685 | 0 | 0 |
| MGMT | P16455 | 0 | 0 |
| MGP | P08493-2 | 0 | 0 |
| MGST1 | P10620-2 | 0 | 0 |
| MGST2 | Q99735 | 0 | 0 |
| MGST3 | O14880 | 175490.3 | 106799.37 |
| MIA | Q16674 | 0 | 0 |
| MIA2 | Q96PC5-10 | 0 | 0 |
| MIA3 | Q5JRA6-2 | 0 | 0 |
| MIB2 | Q96AX9-11 | 0 | 0 |
| MICAL1 | Q8TDZ2-4 | 111098.39 | 0 |
| MICALL1 | Q8N3F8 | 0 | 0 |
| MICOS10 | Q5TGZ0 | 0 | 0 |
| MICOS13 | Q5XKP0 | 124718.695 | 147857.27 |
| MICU1 | Q9BPX6-2 | 65132.758 | 41599.87 |
| MICU2 | Q8IYU8 | 291834.72 | 61617.277 |
| MID1 | O15344-2 | 0 | 0 |
| MIDEAS | Q6PJG2 | 36238.62 | 0 |
| MIEN1 | Q9BRT3 | 0 | 0 |
| MIER1 | Q8N108-12 | 0 | 0 |
| MIF | P14174 | 778970.2 | 288979.72 |
| MIGA1 | Q8NAN2-2 | 0 | 0 |
| MINPP1 | Q9UNW1 | 0 | 0 |
| MIOS | Q9NXC5-2 | 0 | 0 |
| MKI67 | P46013 | 0 | 0 |
| MLEC | Q14165 | 0 | 81425.21 |
| MLF1 | P58340 | 0 | 0 |
| MLF2 | Q15773 | 0 | 0 |
| MLH1 | P40692 | 0 | 0 |
| MLIP | Q5VWP3-2 | 30561.605 | 0 |
| MLIP | Q5VWP3-3 | 37961.375 | 40351.902 |
| MLIP | Q5VWP3-4 | 45825.62 | 52451.6 |
| MLLT1 | Q03111 | 0 | 0 |
| MLLT11 | Q13015 | 0 | 0 |
| MLYCD | O95822-2 | 0 | 0 |

| Gene | ID | s4_44 | s4_45 |
|---|---|---|---|
| MMAA | Q8IVH4 | 0 | 0 |
| MMAB | Q96EY8 | 0 | 0 |
| MME | P08473 | 0 | 0 |
| MMP14 | P50281 | 0 | 0 |
| MMP2 | P08253-2 | 140104.58 | 0 |
| MMP8 | P22894 | 0 | 0 |
| MMP9 | P14780 | 0 | 0 |
| MMRN1 | Q13201 | 0 | 0 |
| MMRN2 | Q9H8L6 | 83434.46 | 36578.996 |
| MMS19 | Q96T76-8 | 0 | 0 |
| MMTAG2 | Q9BU76-3 | 0 | 0 |
| MMUT | P22033 | 90772.61 | 0 |
| MNAT1 | P51948 | 0 | 0 |
| MNDA | P41218 | 0 | 0 |
| MOB1B | Q7L9L4-2 | 0 | 0 |
| MOB3A | Q96BX8 | 0 | 0 |
| MOB4 | Q9Y3A3-2 | 0 | 0 |
| MOCS2 | O96007 | 0 | 0 |
| MOCS3 | O95396 | 0 | 0 |
| MOGS | Q13724-2 | 125947.66 | 272250.66 |
| MON2 | Q7Z3U7-2 | 0 | 0 |
| MORC2 | Q9Y6X9-2 | 0 | 0 |
| MORC3 | Q14149 | 0 | 0 |
| MORF4L1 | Q9UBU8-2 | 0 | 0 |
| MOSPD1 | Q9UJG1-2 | 0 | 0 |
| MOSPD2 | Q8NHP6-2 | 0 | 0 |
| MOV10 | Q9HCE1 | 0 | 0 |
| MOXD1 | Q6UVY6-2 | 0 | 0 |
| MPC1 | Q9Y5U8 | 0 | 0 |
| MPC2 | O95563 | 0 | 0 |
| MPDU1 | O75352-2 | 0 | 0 |
| MPDZ | O75970-2 | 0 | 0 |
| MPDZ | O75970-3 | 0 | 0 |
| MPG | P29372-2 | 0 | 0 |
| MPHOSPH10 | O00566 | 0 | 0 |
| MPHOSPH8 | Q99549 | 0 | 0 |
| MPHOSPH8 | Q99549-2 | 0 | 0 |
| MPI | P34949 | 166417.67 | 0 |
| MPI | P34949-2 | 0 | 0 |
| MPO | P05164-2 | 134645.67 | 0 |
| MPP1 | Q00013-2 | 0 | 0 |
| MPP3 | Q13368 | 0 | 0 |
| MPP6 | Q9NZW5 | 0 | 0 |

| Gene | ID | s4_44 | s4_45 |
| --- | --- | --- | --- |
| MPP7 | Q5T2T1 | 0 | 0 |
| MPPED2 | Q15777-2 | 0 | 0 |
| MPRIP | Q6WCQ1-2 | 0 | 0 |
| MPST | P25325-2 | 548331.9 | 407006.22 |
| MPZ | P25189-2 | 0 | 0 |
| MPZL1 | O95297-2 | 0 | 0 |
| MRC1 | P22897 | 69501.19 | 0 |
| MRC2 | Q9UBG0 | 455200.38 | 0 |
| MRE11 | P49959-2 | 78074.336 | 0 |
| MRFAP1 | Q9Y605 | 0 | 0 |
| MRGBP | Q9NV56 | 0 | 0 |
| MRI1 | Q9BV20 | 0 | 0 |
| MRPL1 | Q9BYD6 | 0 | 0 |
| MRPL10 | Q7Z7H8-2 | 0 | 0 |
| MRPL11 | Q9Y3B7-2 | 0 | 0 |
| MRPL12 | P52815 | 114784.22 | 70152.445 |
| MRPL13 | Q9BYD1 | 0 | 0 |
| MRPL14 | Q6P1L8 | 0 | 0 |
| MRPL15 | Q9P015 | 0 | 0 |
| MRPL16 | Q9NX20 | 0 | 0 |
| MRPL17 | Q9NRX2 | 0 | 0 |
| MRPL19 | P49406 | 0 | 0 |
| MRPL2 | Q5T653 | 51488.555 | 58954.8 |
| MRPL21 | Q7Z2W9 | 0 | 61039.44 |
| MRPL22 | Q9NWU5-2 | 0 | 0 |
| MRPL23 | Q16540 | 0 | 0 |
| MRPL24 | Q96A35 | 0 | 0 |
| MRPL3 | P09001 | 0 | 0 |
| MRPL37 | Q9BZE1 | 0 | 0 |
| MRPL38 | Q96DV4-2 | 0 | 0 |
| MRPL39 | Q9NYK5-2 | 0 | 0 |
| MRPL4 | Q9BYD3 | 0 | 0 |
| MRPL40 | Q9NQ50 | 0 | 0 |
| MRPL41 | Q8IXM3 | 0 | 0 |
| MRPL44 | Q9H9J2 | 59104.12 | 63640.06 |
| MRPL45 | Q9BRJ2 | 0 | 0 |
| MRPL46 | Q9H2W6 | 0 | 0 |
| MRPL47 | Q9HD33-2 | 0 | 0 |
| MRPL48 | Q96GC5-3 | 0 | 0 |
| MRPL49 | Q13405 | 0 | 0 |
| MRPL50 | Q8N5N7 | 0 | 0 |
| MRPL51 | Q4U2R6 | 0 | 51664.742 |
| MRPL53 | Q96EL3 | 0 | 0 |

| Gene | ID | s4_44 | s4_45 |
| --- | --- | --- | --- |
| MRPL57 | Q9BQC6 | 0 | 0 |
| MRPL9 | Q9BYD2 | 0 | 0 |
| MRPS10 | P82664 | 0 | 0 |
| MRPS11 | P82912-2 | 0 | 0 |
| MRPS17 | Q9Y2R5 | 0 | 0 |
| MRPS18A | Q9NVS2-2 | 0 | 0 |
| MRPS18B | Q9Y676 | 0 | 0 |
| MRPS21 | P82921 | 0 | 0 |
| MRPS22 | P82650 | 106469.375 | 0 |
| MRPS23 | Q9Y3D9 | 0 | 0 |
| MRPS25 | P82663-2 | 0 | 0 |
| MRPS25 | P82663 | 0 | 0 |
| MRPS26 | Q9BYN8 | 0 | 0 |
| MRPS27 | Q92552-2 | 0 | 0 |
| MRPS28 | Q9Y2Q9 | 0 | 0 |
| MRPS31 | Q92665 | 0 | 0 |
| MRPS34 | P82930 | 0 | 0 |
| MRPS35 | P82673 | 0 | 0 |
| MRPS36 | P82909 | 0 | 0 |
| MRPS9 | P82933 | 0 | 0 |
| MRRF | Q96E11-3 | 0 | 0 |
| MRTO4 | Q9UKD2 | 0 | 0 |
| MSANTD2 | Q6P1R3-3 | 0 | 0 |
| MSH2 | P43246 | 161393.17 | 0 |
| MSH3 | P20585 | 0 | 0 |
| MSH6 | P52701 | 0 | 0 |
| MSH6 | P52701-3 | 0 | 0 |
| MSI1 | O43347 | 0 | 0 |
| MSI2 | Q96DH6-2 | 0 | 0 |
| MSL1 | Q68DK7 | 0 | 0 |
| MSLN | Q13421-4 | 0 | 0 |
| MSMO1 | Q15800-2 | 0 | 0 |
| MSN | P26038 | 876924.867 | 899736.7 |
| MSRA | Q9UJ68-2 | 0 | 0 |
| MSRB3 | Q8IXL7-2 | 0 | 0 |
| MTA1 | Q13330 | 0 | 0 |
| MTA1 | Q13330-3 | 0 | 0 |
| MTA2 | O94776 | 0 | 0 |
| MTA3 | Q9BTC8-2 | 0 | 0 |
| MTAP | Q13126 | 338509.1 | 556537.1 |
| MTAP | Q13126-2 | 0 | 0 |
| MTARC2 | Q969Z3 | 0 | 0 |
| MT-ATP6 | P00846 | 0 | 0 |

| Gene | ID | s4_44 | s4_45 |
| --- | --- | ---: | ---: |
| MT-ATP8 | P03928 | 0 | 0 |
| MTCH1 | Q9NZJ7-2 | 61543.754 | 72322.26 |
| MTCH2 | Q9Y6C9 | 83896.625 | 92580.08 |
| MT-CO1 | P00395 | 123434.25 | 127722.99 |
| MT-CO2 | P00403 | 354722.66 | 218404.16 |
| MT-CO3 | P00414 | 0 | 0 |
| MT-CYB | P00156 | 0 | 0 |
| MTDH | Q86UE4 | 0 | 0 |
| MTFR1L | Q9H019-3 | 0 | 0 |
| MTG2 | Q9H4K7 | 0 | 0 |
| MTHFD1 | P11586 | 422418.14 | 444716.49 |
| MTHFD1L | Q6UB35 | 0 | 0 |
| MTHFR | P42898-2 | 0 | 0 |
| MTHFS | P49914-2 | 0 | 0 |
| MTHFSD | Q2M296-2 | 0 | 0 |
| MTM1 | Q13496 | 0 | 0 |
| MTMR1 | Q13613-2 | 0 | 0 |
| MTMR12 | Q9C0I1-2 | 0 | 0 |
| MTMR2 | Q13614 | 0 | 0 |
| MTMR6 | Q9Y217-2 | 0 | 0 |
| MT-ND1 | P03886 | 60189.242 | 97472.75 |
| MT-ND2 | P03891 | 0 | 0 |
| MT-ND3 | P03897 | 0 | 0 |
| MT-ND4 | P03905 | 0 | 0 |
| MT-ND5 | P03915 | 0 | 69696.86 |
| MT-ND6 | P03923 | 0 | 0 |
| MTOR | P42345 | 0 | 0 |
| MTPN | P58546 | 120820.086 | 0 |
| MTR | Q99707-2 | 128872.766 | 0 |
| MTRES1 | Q9P0P8 | 0 | 0 |
| MTREX | P42285 | 0 | 0 |
| MTSS2 | Q765P7 | 0 | 0 |
| MTURN | Q8N3F0 | 0 | 0 |
| MTX1 | Q13505-3 | 0 | 0 |
| MTX1 | Q13505 | 0 | 0 |
| MTX2 | O75431 | 101786.86 | 95784.03 |
| MTX3 | Q5HYI7 | 0 | 0 |
| MUC5B | Q9HC84 | 0 | 0 |
| MUSTN1 | Q8IVN3 | 0 | 0 |
| MVB12A | Q96EY5-2 | 85988.93 | 54012.027 |
| MVB12B | Q9H7P6-2 | 0 | 0 |
| MVD | P53602 | 0 | 0 |
| MVK | Q03426 | 0 | 0 |

| Gene | ID | s4_44 | s4_45 |
|---|---|---|---|
| MVP | Q14764 | 81209.11 | 0 |
| MXRA5 | Q9NR99 | 56218.54 | 69055.86 |
| MXRA7 | P84157-2 | 0 | 0 |
| MXRA7 | P84157-3 | 0 | 0 |
| MXRA8 | Q9BRK3-2 | 0 | 0 |
| MYADM | Q96S97 | 441805.83 | 137488.22 |
| MYBBP1A | Q9BQG0-2 | 95143.89 | 0 |
| MYBPC1 | Q00872-4 | 10486735.07 | 6837393.083 |
| MYBPC1 | Q00872-6 | 10633272.75 | 6425998.28 |
| MYBPC1 | Q00872-7 | 10723105.52 | 6541196.532 |
| MYBPC2 | Q14324 | 862962.35 | 2053789.9 |
| MYBPH | Q13203 | 889795.244 | 1170320.477 |
| MYCBP | Q99417 | 0 | 0 |
| MYCBP2 | O75592-2 | 0 | 0 |
| MYDGF | Q969H8 | 85509.664 | 0 |
| MYEF2 | Q9P2K5-2 | 0 | 0 |
| MYEF2 | Q9P2K5 | 0 | 0 |
| MYG1 | Q9HB07 | 248143.78 | 0 |
| MYH1 | P12882 | 18283393.2 | 23047278.46 |
| MYH10 | P35580-2 | 1096426.4 | 1293842.375 |
| MYH11 | P35749-2 | 649947.816 | 1022454.06 |
| MYH11 | P35749-3 | 123537.89 | 112143.58 |
| MYH13 | Q9UKX3 | 27604548.25 | 37153377.63 |
| MYH14 | Q7Z406-2 | 678943.546 | 1619002.48 |
| MYH15 | Q9Y2K3 | 0 | 0 |
| MYH2 | Q9UKX2 | 18445434.36 | 23615488.93 |
| MYH3 | P11055 | 41119471.06 | 64200563.3 |
| MYH4 | Q9Y623 | 25299884.26 | 28715337.27 |
| MYH6 | P13533 | 10582888.42 | 30855688.53 |
| MYH7 | P12883 | 10798170.22 | 26222322.6 |
| MYH7B | A7E2Y1 | 3720698.8 | 12014928.9 |
| MYH7B | A7E2Y1-3 | 0 | 0 |
| MYH8 | P13535 | 26435483.1 | 26169231.08 |
| MYH9 | P35579 | 2110502.96 | 2226345.666 |
| MYL1 | P05976 | 18469680.82 | 15985462.51 |
| MYL1 | P05976-2 | 16366557.3 | 13607733.94 |
| MYL10 | Q9BUA6 | 698985.4 | 0 |
| MYL12B | O14950 | 1045540.61 | 1419077.56 |
| MYL2 | P10916 | 5588981 | 8021522.5 |
| MYL3 | P08590 | 1965876.95 | 5787296.984 |
| MYL4 | P12829 | 792455.04 | 18089637.89 |
| MYL5 | Q02045 | 3803989.805 | 5339915 |
| MYL6 | P60660 | 808231.66 | 1114234.42 |

| Gene | ID | s4_44 | s4_45 |
|---|---|---|---|
| MYL6 | P60660-2 | 803275.22 | 1112916.21 |
| MYL6B | P14649 | 2980388.27 | 4618058.19 |
| MYL9 | P24844 | 741153.93 | 1144782.28 |
| MYLK | Q15746-11 | 249109.97 | 0 |
| MYLK2 | Q9H1R3 | 142101.81 | 0 |
| MYLPF | Q96A32 | 16646376.74 | 34765491.83 |
| MYO18A | Q92614-2 | 308350.23 | 52252.105 |
| MYO18B | Q8IUG5 | 73051.88 | 66158.625 |
| MYO18B | Q8IUG5-2 | 0 | 0 |
| MYO1B | O43795-2 | 254472.04 | 71083.73 |
| MYO1C | O00159 | 348546.68 | 519293.16 |
| MYO1C | O00159-2 | 0 | 0 |
| MYO1D | O94832 | 0 | 0 |
| MYO1E | Q12965 | 44846.46 | 0 |
| MYO1G | B0I1T2-3 | 0 | 0 |
| MYO5C | Q9NQX4 | 0 | 0 |
| MYO6 | Q9UM54-1 | 0 | 46106.824 |
| MYO9B | Q13459-2 | 0 | 0 |
| MYOC | Q99972 | 0 | 0 |
| MYOF | Q9NZM1-3 | 301221.28 | 0 |
| MYOF | Q9NZM1-2 | 114267.42 | 0 |
| MYOF | Q9NZM1-6 | 87850.11 | 0 |
| MYOM1 | P52179-2 | 1416646.94 | 1731657.94 |
| MYOM1 | P52179 | 527558.6 | 487777.28 |
| MYOM2 | P54296 | 1672190.15 | 1649091.81 |
| MYOM3 | Q5VTT5 | 971577.544 | 943459.88 |
| MYOT | Q9UBF9 | 602675.292 | 1266682.73 |
| MYOZ1 | Q9NP98 | 1630161.27 | 1483775.04 |
| MYOZ2 | Q9NPC6 | 503342.18 | 95417.234 |
| MYOZ3 | Q8TDC0-2 | 0 | 0 |
| MYOZ3 | Q8TDC0 | 0 | 0 |
| MYPN | Q86TC9 | 120686.14 | 61747.69 |
| MZT1 | Q08AG7 | 49502.703 | 48903.53 |
| N4BP1 | O75113 | 0 | 0 |
| N4BP2 | Q86UW6-2 | 0 | 0 |
| NAA10 | P41227 | 0 | 0 |
| NAA10 | P41227-2 | 0 | 0 |
| NAA15 | Q9BXJ9 | 85484.57 | 0 |
| NAA25 | Q14CX7 | 0 | 0 |
| NAA50 | Q9GZZ1 | 0 | 0 |
| NAB2 | Q15742 | 0 | 0 |
| NABP2 | Q9BQ15 | 0 | 0 |
| NACA | E9PAV3 | 375345.07 | 865997.45 |

| Gene | ID | s4_44 | s4_45 |
| --- | --- | --- | --- |
| NACA2 | Q9H009 | 0 | 0 |
| NACC1 | Q96RE7 | 0 | 0 |
| NADK2 | Q4G0N4 | 0 | 0 |
| NADK2 | Q4G0N4-2 | 0 | 0 |
| NAE1 | Q13564-2 | 160676.78 | 0 |
| NAF1 | Q96HR8-2 | 0 | 0 |
| NAGA | P17050 | 77130.33 | 0 |
| NAGK | Q9UJ70 | 180052.36 | 0 |
| NAGK | Q9UJ70-2 | 0 | 0 |
| NAGLU | P54802 | 0 | 0 |
| NAMPT | P43490 | 114786.26 | 0 |
| NANP | Q8TBE9 | 0 | 0 |
| NANS | Q9NR45 | 168785.44 | 0 |
| NAP1L1 | P55209-2 | 514805.34 | 1084539.1 |
| NAP1L4 | Q99733-2 | 556542 | 564931.6 |
| NAPA | P54920 | 227066.12 | 0 |
| NAPG | Q99747-2 | 0 | 0 |
| NAPRT | Q6XQN6-2 | 100120.67 | 0 |
| NARS1 | O43776 | 264858.44 | 0 |
| NASP | P49321 | 409942.28 | 721275.1 |
| NASP | P49321-4 | 355050.72 | 514261.4 |
| NAT10 | Q9H0A0 | 0 | 0 |
| NAT10 | Q9H0A0-2 | 0 | 0 |
| NAXD | Q8IW45 | 0 | 0 |
| NAXD | Q8IW45-2 | 0 | 0 |
| NAXE | Q8NCW5-2 | 0 | 0 |
| NBAS | A2RRP1-2 | 0 | 0 |
| NBAS | A2RRP1 | 0 | 0 |
| NBN | O60934 | 0 | 0 |
| NBPF19 | A0A087WUL8 | 0 | 0 |
| NBPF9 | P0DPF3 | 0 | 0 |
| NCALD | P61601 | 177832.22 | 0 |
| NCAM1 | P13591-1 | 416304.003 | 57571.9 |
| NCAM2 | O15394 | 0 | 0 |
| NCAPD2 | Q15021 | 0 | 0 |
| NCAPG | Q9BPX3 | 0 | 0 |
| NCAPH | Q15003 | 0 | 0 |
| NCBP1 | Q09161 | 92654.234 | 0 |
| NCBP2 | P52298 | 0 | 0 |
| NCBP3 | Q53F19 | 0 | 0 |
| NCBP3 | Q53F19-2 | 0 | 0 |
| NCCRP1 | Q6ZVX7 | 0 | 0 |
| NCDN | Q9UBB6-2 | 0 | 0 |

| Gene | ID | s4_44 | s4_45 |
| --- | --- | --- | --- |
| NCEH1 | Q6PIU2-2 | 0 | 0 |
| NCF1B | A6NI72 | 0 | 0 |
| NCK1 | P16333 | 0 | 0 |
| NCK2 | O43639 | 0 | 0 |
| NCKAP1 | Q9Y2A7-2 | 309272.75 | 0 |
| NCL | P19338 | 1566864.2 | 2091747.586 |
| NCLN | Q969V3-2 | 0 | 29723.332 |
| NCOA5 | Q9HCD5 | 0 | 0 |
| NCOR1 | O75376-2 | 0 | 0 |
| NCOR2 | Q9Y618-4 | 0 | 0 |
| NCS1 | P62166 | 0 | 0 |
| NCSTN | Q92542-2 | 107170.01 | 0 |
| NDC1 | Q9BTX1-2 | 0 | 0 |
| NDE1 | Q9NXR1-1 | 0 | 0 |
| NDEL1 | Q9GZM8-2 | 0 | 0 |
| NDFIP1 | Q9BT67-2 | 0 | 0 |
| NDRG1 | Q92597 | 0 | 0 |
| NDRG2 | Q9UN36 | 476660.4 | 526397.3 |
| NDRG2 | Q9UN36-3 | 0 | 0 |
| NDRG3 | Q9UGV2 | 0 | 0 |
| NDUFA1 | O15239 | 0 | 0 |
| NDUFA10 | O95299 | 550746.54 | 44021.195 |
| NDUFA10 | O95299-2 | 0 | 0 |
| NDUFA11 | Q86Y39-2 | 0 | 0 |
| NDUFA11 | Q86Y39 | 94973.47 | 120025.08 |
| NDUFA12 | Q9UI09 | 0 | 0 |
| NDUFA13 | Q9P0J0-2 | 0 | 0 |
| NDUFA13 | Q9P0J0 | 79173.98 | 86618.97 |
| NDUFA2 | O43678 | 61303.047 | 72448.91 |
| NDUFA3 | O95167 | 53582.184 | 60752.73 |
| NDUFA4 | O00483 | 0 | 0 |
| NDUFA5 | Q16718 | 0 | 0 |
| NDUFA5 | Q16718-2 | 0 | 0 |
| NDUFA6 | P56556 | 0 | 78387.93 |
| NDUFA7 | O95182 | 0 | 0 |
| NDUFA8 | P51970 | 226465.48 | 271036.62 |
| NDUFA9 | Q16795 | 135896.567 | 115564.17 |
| NDUFAB1 | O14561 | 0 | 478155.8 |
| NDUFAF1 | Q9Y375 | 0 | 0 |
| NDUFAF3 | Q9BU61 | 0 | 0 |
| NDUFAF4 | Q9P032 | 0 | 0 |
| NDUFAF5 | Q5TEU4 | 0 | 0 |
| NDUFAF6 | Q330K2-2 | 0 | 0 |

| Gene | ID | s4_44 | s4_45 |
| --- | --- | --- | --- |
| NDUFB1 | O75438 | 0 | 0 |
| NDUFB10 | O96000 | 56757.004 | 59395.086 |
| NDUFB11 | Q9NX14-2 | 0 | 0 |
| NDUFB2 | O95178 | 0 | 0 |
| NDUFB3 | O43676 | 0 | 0 |
| NDUFB4 | O95168-2 | 0 | 0 |
| NDUFB5 | O43674 | 31872.043 | 25075.498 |
| NDUFB5 | O43674-2 | 0 | 0 |
| NDUFB6 | O95139 | 62762.723 | 83425.086 |
| NDUFB7 | P17568 | 45810.383 | 52911.2 |
| NDUFB8 | O95169 | 0 | 0 |
| NDUFB8 | O95169-3 | 0 | 0 |
| NDUFB9 | Q9Y6M9 | 0 | 0 |
| NDUFC2 | O95298 | 0 | 0 |
| NDUFS1 | P28331-2 | 514020.01 | 730678.65 |
| NDUFS2 | O75306 | 98631.1 | 113662.65 |
| NDUFS3 | O75489 | 312156.45 | 115170.414 |
| NDUFS4 | O43181 | 0 | 0 |
| NDUFS5 | O43920 | 48483.78 | 0 |
| NDUFS6 | O75380 | 195642.18 | 73282.734 |
| NDUFS7 | O75251 | 0 | 0 |
| NDUFS7 | O75251-2 | 0 | 0 |
| NDUFS8 | O00217 | 65224.92 | 74614.195 |
| NDUFV1 | P49821-2 | 375826.77 | 497706.34 |
| NDUFV2 | P19404 | 197300.714 | 61207.094 |
| NDUFV3 | P56181-2 | 49193.855 | 0 |
| NDUFV3 | P56181 | 51211.004 | 0 |
| NEB | P20929-2 | 2154832.9 | 2173546.24 |
| NEB | P20929-3 | 1871190.8 | 1725060.24 |
| NEBL | O76041 | 0 | 0 |
| NEBL | O76041-2 | 0 | 0 |
| NECAP1 | Q8NC96 | 92479.57 | 0 |
| NECAP1 | Q8NC96-2 | 0 | 0 |
| NECAP2 | Q9NVZ3-2 | 53673.06 | 0 |
| NECTIN1 | Q15223 | 0 | 0 |
| NECTIN2 | Q92692-2 | 0 | 0 |
| NECTIN3 | Q9NQS3-2 | 0 | 0 |
| NEDD1 | Q8NHV4-2 | 0 | 0 |
| NEDD4 | P46934-4 | 48707.977 | 52963.68 |
| NEDD4L | Q96PU5-2 | 0 | 0 |
| NEDD8 | Q15843 | 99913.555 | 0 |
| NEFH | P12036-2 | 71253.17 | 94464.016 |
| NEFL | P07196 | 85586.234 | 131042.56 |

| Gene | ID | s4_44 | s4_45 |
| --- | --- | --- | --- |
| NEFM | P07197 | 96311.53 | 135652.25 |
| NEGR1 | Q7Z3B1 | 104480.6 | 0 |
| NEK6 | Q9HC98 | 0 | 0 |
| NEK7 | Q8TDX7 | 73865.32 | 0 |
| NEK9 | Q8TD19 | 171192.44 | 0 |
| NELFA | Q9H3P2 | 0 | 0 |
| NELFB | Q8WX92-2 | 0 | 0 |
| NELFCD | Q8IXH7-4 | 0 | 0 |
| NELFE | P18615-3 | 0 | 0 |
| NEMF | O60524-3 | 0 | 0 |
| NENF | Q9UMX5 | 0 | 0 |
| NEO1 | Q92859-2 | 0 | 0 |
| NES | P48681 | 2934809.75 | 4574643.32 |
| NEXN | Q0ZGT2 | 513441.97 | 471996.44 |
| NEXN | Q0ZGT2-2 | 563271.814 | 518476.64 |
| NF1 | P21359-2 | 0 | 0 |
| NFATC1 | O95644-4 | 0 | 0 |
| NFATC4 | Q14934-2 | 0 | 0 |
| NFIA | Q12857-3 | 0 | 51974.477 |
| NFIB | O00712-4 | 0 | 0 |
| NFIB | O00712 | 65741.766 | 67780.8 |
| NFIC | P08651-2 | 58921.676 | 65314.72 |
| NFIX | Q14938-4 | 109632.91 | 0 |
| NFIX | Q14938-6 | 54812.44 | 71621.8 |
| NFKB1 | P19838-2 | 0 | 0 |
| NFKB2 | Q00653-4 | 0 | 0 |
| NFRKB | Q6P4R8-2 | 0 | 0 |
| NFS1 | Q9Y697-2 | 0 | 0 |
| NFU1 | Q9UMS0-3 | 0 | 0 |
| NFXL1 | Q6ZNB6-2 | 0 | 0 |
| NFYA | P23511-2 | 0 | 0 |
| NFYB | P25208 | 0 | 0 |
| NFYC | Q13952-2 | 0 | 0 |
| NGDN | Q8NEJ9-2 | 0 | 0 |
| NGFR | P08138 | 0 | 0 |
| NGFR | P08138-2 | 0 | 0 |
| NGLY1 | Q96IV0-2 | 0 | 0 |
| NHEJ1 | Q9H9Q4-2 | 0 | 0 |
| NHLRC1 | Q6VVB1 | 0 | 0 |
| NHLRC2 | Q8NBF2 | 148182.95 | 0 |
| NHLRC3 | Q5JS37-2 | 0 | 0 |
| NHP2 | Q9NX24 | 0 | 0 |
| NHSL2 | Q5HYW2-2 | 0 | 0 |

| Gene | ID | s4_44 | s4_45 |
|---|---|---|---|
| NIBAN1 | Q9BZQ8 | 205834.64 | 0 |
| NIBAN2 | Q96TA1-2 | 104604.84 | 0 |
| NID1 | P14543 | 734773.58 | 837872.147 |
| NID2 | Q14112-2 | 567682.128 | 426754.678 |
| NID2 | Q14112 | 346658.38 | 389190.97 |
| NIF3L1 | Q9GZT8-2 | 153078.61 | 0 |
| NIFK | Q9BYG3 | 0 | 0 |
| NIP7 | Q9Y221 | 0 | 0 |
| NIPBL | Q6KC79-2 | 0 | 0 |
| NIPSNAP1 | Q9BPW8 | 0 | 0 |
| NIPSNAP2 | O75323 | 0 | 0 |
| NIPSNAP3A | Q9UFN0 | 584684.5 | 0 |
| NIPSNAP3B | Q9BS92 | 0 | 0 |
| NISCH | Q9Y2I1-3 | 0 | 0 |
| NIT1 | Q86X76-3 | 94118.94 | 0 |
| NIT2 | Q9NQR4 | 116761.445 | 0 |
| NKAPD1 | Q6ZUT1-2 | 0 | 0 |
| NKIRAS2 | Q9NYR9-2 | 0 | 0 |
| NKRF | O15226-2 | 0 | 0 |
| NLE1 | Q9NVX2 | 0 | 0 |
| NLN | Q9BYT8 | 109646.48 | 0 |
| NLRX1 | Q86UT6 | 0 | 0 |
| NMD3 | Q96D46 | 0 | 0 |
| NME1 | P15531-2 | 193867.28 | 0 |
| NME2 | P22392-2 | 424511 | 0 |
| NME4 | O00746-2 | 0 | 0 |
| NMNAT1 | Q9HAN9 | 0 | 0 |
| NMT1 | P30419-2 | 170171.47 | 0 |
| NMT2 | O60551 | 0 | 0 |
| NNMT | P40261 | 200992.3 | 0 |
| NNT | Q13423 | 265015.176 | 192810.5 |
| NOB1 | Q9ULX3 | 0 | 0 |
| NOC3L | Q8WTT2 | 0 | 0 |
| NOC4L | Q9BVI4 | 0 | 0 |
| NOL10 | Q9BSC4-2 | 0 | 0 |
| NOL11 | Q9H8H0 | 0 | 0 |
| NOL3 | O60936-3 | 0 | 0 |
| NOL3 | O60936-1 | 0 | 0 |
| NOL6 | Q9H6R4-4 | 0 | 0 |
| NOL8 | Q76FK4-4 | 0 | 0 |
| NOL9 | Q5SY16 | 0 | 0 |
| NOLC1 | Q14978-2 | 0 | 0 |
| NOMO1 | Q15155 | 62385.92 | 62768.316 |

| Gene | ID | s4_44 | s4_45 |
| --- | --- | --- | --- |
| NOMO2 | Q5JPE7-2 | 197105.64 | 62768.316 |
| NOMO3 | P69849 | 0 | 0 |
| NONO | Q15233 | 397136.67 | 870412.28 |
| NOP10 | Q9NPE3 | 0 | 0 |
| NOP2 | P46087-2 | 0 | 0 |
| NOP53 | Q9NZM5 | 0 | 0 |
| NOP56 | O00567 | 341011.4 | 0 |
| NOP58 | Q9Y2X3 | 177137.787 | 43254.523 |
| NOP9 | Q86U38 | 0 | 0 |
| NOS1 | P29475-5 | 0 | 0 |
| NOSIP | Q9Y314 | 0 | 0 |
| NOTCH2 | Q04721 | 0 | 0 |
| NOTCH3 | Q9UM47 | 0 | 0 |
| NPC1 | O15118-2 | 0 | 0 |
| NPC2 | P61916-2 | 0 | 0 |
| NPEPL1 | Q8NDH3-2 | 0 | 0 |
| NPEPPS | P55786 | 567752.2 | 901301.6 |
| NPL | Q9BXD5-2 | 0 | 0 |
| NPLOC4 | Q8TAT6-2 | 279649.94 | 0 |
| NPM1 | P06748-2 | 2925809.95 | 2539608.2 |
| NPM3 | O75607 | 70487.92 | 0 |
| NPR2 | P20594-2 | 0 | 0 |
| NPR3 | P17342-2 | 0 | 0 |
| NPTN | Q9Y639-1 | 0 | 0 |
| NQO2 | P16083 | 0 | 0 |
| NR2F2 | P24468-2 | 0 | 0 |
| NR3C1 | P04150-10 | 0 | 0 |
| NRAP | Q86VF7-2 | 0 | 0 |
| NRAS | P01111 | 290321.78 | 0 |
| NRBP1 | Q9UHY1 | 357655.12 | 62249.66 |
| NRDC | O43847-2 | 0 | 0 |
| NRF1 | Q16656-2 | 0 | 0 |
| NRK | Q7Z2Y5 | 0 | 0 |
| NRM | Q8IXM6 | 51733.59 | 57440.227 |
| NRP1 | O14786 | 140368.02 | 0 |
| NRP2 | O60462-2 | 0 | 0 |
| NRXN1 | P58400-1 | 0 | 0 |
| NSA2 | O95478 | 0 | 45617.43 |
| NSD2 | O96028 | 0 | 0 |
| NSD3 | Q9BZ95-2 | 0 | 0 |
| NSDHL | Q15738 | 0 | 0 |
| NSF | P46459 | 137689.52 | 0 |
| NSF | P46459-2 | 0 | 0 |

| Gene | ID | s4_44 | s4_45 |
| --- | --- | --- | --- |
| NSFL1C | Q9UNZ2-5 | 215264.6 | 0 |
| NSMCE1 | Q8WV22 | 0 | 0 |
| NSMCE2 | Q96MF7 | 0 | 0 |
| NSMCE4A | Q9NXX6 | 0 | 0 |
| NSMCE4A | Q9NXX6-2 | 0 | 0 |
| NSRP1 | Q9H0G5 | 0 | 0 |
| NSUN2 | Q08J23-2 | 165414.1 | 0 |
| NSUN6 | Q8TEA1 | 0 | 0 |
| NT5C | Q8TCD5 | 131654.12 | 0 |
| NT5C1A | Q9BXI3 | 0 | 0 |
| NT5C2 | P49902 | 312226.4 | 0 |
| NT5C3A | Q9H0P0-1 | 0 | 0 |
| NT5C3B | Q969T7-2 | 0 | 0 |
| NT5DC1 | Q5TFE4 | 0 | 0 |
| NT5DC2 | Q9H857-2 | 0 | 0 |
| NT5DC3 | Q86UY8-2 | 0 | 0 |
| NT5E | P21589 | 285231.674 | 0 |
| NTAN1 | Q96AB6 | 0 | 0 |
| NTHL1 | P78549-2 | 0 | 0 |
| NTM | Q9P121-2 | 0 | 0 |
| NTMT1 | Q9BV86 | 131316.27 | 0 |
| NTPCR | Q9BSD7 | 0 | 0 |
| NUAK1 | O60285 | 0 | 0 |
| NUB1 | Q9Y5A7-2 | 0 | 0 |
| NUBP1 | P53384-2 | 175639.12 | 0 |
| NUBP2 | Q9Y5Y2 | 142657.19 | 0 |
| NUBPL | Q8TB37 | 948372.8 | 0 |
| NUCB1 | Q02818 | 333973.8 | 400156.34 |
| NUCB2 | P80303-2 | 0 | 0 |
| NUCKS1 | Q9H1E3 | 89866.67 | 0 |
| NUDC | Q9Y266 | 0 | 0 |
| NUDCD1 | Q96RS6 | 128892.8 | 0 |
| NUDCD1 | Q96RS6-2 | 0 | 0 |
| NUDCD2 | Q8WVJ2 | 0 | 0 |
| NUDCD3 | Q8IVD9 | 0 | 0 |
| NUDT1 | P36639-2 | 0 | 0 |
| NUDT16 | Q96DE0 | 111950.56 | 0 |
| NUDT16L1 | Q9BRJ7 | 0 | 0 |
| NUDT2 | P50583 | 0 | 0 |
| NUDT21 | O43809 | 82710.43 | 284646.89 |
| NUDT3 | O95989 | 0 | 0 |
| NUDT4 | Q9NZJ9 | 0 | 0 |
| NUDT4B | A0A024RBG1 | 0 | 0 |

| Gene | ID | s4_44 | s4_45 |
| --- | --- | --- | --- |
| NUDT5 | Q9UKK9 | 203820.25 | 0 |
| NUDT9 | Q9BW91-2 | 0 | 0 |
| NUFIP2 | Q7Z417 | 0 | 0 |
| NUMA1 | Q14980 | 438192.445 | 217712.21 |
| NUMA1 | Q14980-2 | 439295.665 | 217712.21 |
| NUMBL | Q9Y6R0 | 0 | 0 |
| NUP107 | P57740-2 | 0 | 0 |
| NUP107 | P57740 | 37190.258 | 36913.08 |
| NUP133 | Q8WUM0 | 62724.523 | 72729.125 |
| NUP153 | P49790-3 | 0 | 0 |
| NUP153 | P49790 | 63400.137 | 56329.133 |
| NUP153 | P49790-2 | 0 | 0 |
| NUP155 | O75694 | 39123.953 | 50511.49 |
| NUP160 | Q12769 | 32179.45 | 37017.594 |
| NUP188 | Q5SRE5-2 | 0 | 0 |
| NUP205 | Q92621 | 0 | 84528.22 |
| NUP210 | Q8TEM1 | 97762.955 | 89665.81 |
| NUP214 | P35658-2 | 62475.555 | 72762.01 |
| NUP35 | Q8NFH5-2 | 48546.633 | 69660.09 |
| NUP35 | Q8NFH5 | 0 | 0 |
| NUP37 | Q8NFH4 | 0 | 0 |
| NUP42 | O15504 | 0 | 43920.203 |
| NUP43 | Q8NFH3 | 0 | 0 |
| NUP50 | Q9UKX7-2 | 0 | 0 |
| NUP54 | Q7Z3B4-2 | 0 | 0 |
| NUP54 | Q7Z3B4-3 | 47553.957 | 62063.906 |
| NUP58 | Q9BVL2-2 | 68236.2 | 75591.945 |
| NUP62 | P37198 | 81623.08 | 86992.22 |
| NUP85 | Q9BW27 | 0 | 0 |
| NUP88 | Q99567 | 55870.17 | 63062.742 |
| NUP93 | Q8N1F7 | 350462.638 | 116391.81 |
| NUP98 | P52948-2 | 0 | 0 |
| NUP98 | P52948-5 | 57462.645 | 61008.824 |
| NUTF2 | P61970 | 533387.06 | 1552053.9 |
| NVL | O15381-2 | 0 | 0 |
| NXF1 | Q9UBU9 | 50557.29 | 57957.63 |
| NXN | Q6DKJ4 | 130134.625 | 0 |
| NXT1 | Q9UKK6 | 0 | 0 |
| NYNRIN | Q9P2P1 | 0 | 0 |
| OAT | P04181 | 164089.53 | 0 |
| OAT | P04181-2 | 0 | 0 |
| OBSCN | Q5VST9-3 | 648893.29 | 611513.746 |
| OBSCN | Q5VST9-6 | 677639.58 | 633457.9 |

| Gene | ID | s4_44 | s4_45 |
| --- | --- | --- | --- |
| OBSCN | Q5VST9-2 | 257111.29 | 242676.94 |
| OBSL1 | O75147-1 | 0 | 0 |
| OBSL1 | O75147 | 105908.73 | 101309.7 |
| OCIAD1 | Q9NX40 | 76771.266 | 75240.82 |
| OCIAD1 | Q9NX40-2 | 0 | 0 |
| OCIAD2 | Q56VL3 | 0 | 0 |
| ODF2 | Q5BJF6-2 | 0 | 0 |
| ODR4 | Q5SWX8-4 | 0 | 0 |
| OGA | O60502 | 165664.14 | 0 |
| OGA | O60502-4 | 0 | 0 |
| OGDH | Q02218 | 270571.7 | 253533.34 |
| OGFOD1 | Q8N543-2 | 0 | 0 |
| OGFOD3 | Q6PK18-2 | 0 | 0 |
| OGFR | Q9NZT2-2 | 0 | 0 |
| OGN | P20774 | 1904098.05 | 1758001.585 |
| OGT | O15294 | 55676.176 | 53619.13 |
| OLA1 | Q9NTK5 | 507336.47 | 697786.8 |
| OLA1 | Q9NTK5-3 | 0 | 0 |
| OLFM4 | Q6UX06 | 0 | 0 |
| OLFML1 | Q6UWY5 | 0 | 0 |
| OLFML3 | Q9NRN5-2 | 145795.55 | 0 |
| OMA1 | Q96E52 | 0 | 0 |
| OMD | Q99983 | 0 | 0 |
| OPA1 | O60313-10 | 65080.746 | 44323.715 |
| OPLAH | O14841 | 0 | 0 |
| OPTN | Q96CV9-2 | 0 | 0 |
| OR52P1P | Q8NH57 | 0 | 0 |
| ORC2 | Q13416 | 0 | 0 |
| ORC4 | O43929-2 | 0 | 0 |
| ORM1 | P02763 | 0 | 0 |
| ORM2 | P19652 | 0 | 0 |
| ORMDL1 | Q9P0S3 | 0 | 0 |
| ORMDL2 | Q53FV1 | 0 | 0 |
| ORMDL3 | Q8N138-4 | 0 | 0 |
| OS9 | Q13438-2 | 20897.094 | 0 |
| OSBP | P22059 | 104556.81 | 0 |
| OSBPL11 | Q9BXB4 | 0 | 0 |
| OSBPL1A | Q9BXW6 | 88213.63 | 0 |
| OSBPL6 | Q9BZF3-2 | 0 | 0 |
| OSBPL8 | Q9BZF1-2 | 0 | 0 |
| OSBPL9 | Q96SU4-2 | 0 | 0 |
| OSGEP | Q9NPF4 | 0 | 0 |
| OSMR | Q99650 | 0 | 0 |

| Gene | ID | s4_44 | s4_45 |
| --- | --- | --- | --- |
| OSR1 | Q8TAX0 | 0 | 0 |
| OST4 | P0C6T2 | 0 | 0 |
| OSTC | Q9NRP0-2 | 0 | 0 |
| OSTF1 | Q92882 | 120892.555 | 0 |
| OTOG | Q6ZRI0 | 0 | 0 |
| OTUB1 | Q96FW1 | 199400.27 | 283563.66 |
| OTUD4 | Q01804 | 0 | 0 |
| OTUD4 | Q01804-3 | 59173.5 | 60921.098 |
| OTUD6B | Q8N6M0-2 | 0 | 0 |
| OTUD7B | Q6GQQ9-2 | 0 | 0 |
| OTULIN | Q96BN8 | 0 | 0 |
| OXCT1 | P55809 | 230181.6 | 0 |
| OXR1 | Q8N573-2 | 0 | 0 |
| OXSM | Q9NWU1 | 0 | 0 |
| OXSR1 | O95747 | 267500.62 | 301562.6 |
| P3H1 | Q32P28 | 170733.39 | 69807.625 |
| P3H1 | Q32P28-3 | 0 | 0 |
| P3H2 | Q8IVL5-2 | 0 | 0 |
| P3H3 | Q8IVL6 | 0 | 0 |
| P3H4 | Q92791 | 0 | 0 |
| P4HA1 | P13674 | 214057.05 | 463952.3 |
| P4HA1 | P13674-2 | 0 | 0 |
| P4HA2 | O15460-2 | 134462.42 | 0 |
| P4HB | P07237 | 1011488.71 | 1695476.093 |
| PA2G4 | Q9UQ80 | 697916.2 | 963875.6 |
| PABPC1 | P11940 | 542917.76 | 715041.576 |
| PABPC4 | Q13310-2 | 735930.277 | 676178.595 |
| PABPN1 | Q86U42-2 | 254321.75 | 0 |
| PACS1 | Q6VY07-2 | 0 | 0 |
| PACS2 | Q86VP3-2 | 0 | 0 |
| PACSIN2 | Q9UNF0-2 | 66572.22 | 0 |
| PACSIN3 | Q9UKS6 | 476670.53 | 1198251.1 |
| PADI2 | Q9Y2J8 | 403603.94 | 704464.9 |
| PADI4 | Q9UM07 | 0 | 0 |
| PAEP | P09466-2 | 151943.45 | 0 |
| PAF1 | Q8N7H5-3 | 0 | 0 |
| PAFAH1B1 | P43034 | 161791.1 | 0 |
| PAFAH1B2 | P68402 | 623797.25 | 537653.7 |
| PAFAH1B3 | Q15102 | 138783.3 | 0 |
| PAICS | P22234 | 337478.254 | 79298.02 |
| PAICS | P22234-2 | 0 | 0 |
| PAIP1 | Q9H074-2 | 307912.88 | 0 |
| PAIP1 | Q9H074 | 0 | 0 |

| Gene | ID | s4_44 | s4_45 |
| --- | --- | --- | --- |
| PAK1 | Q13153-2 | 193984.33 | 591476 |
| PAK1IP1 | Q9NWT1 | 0 | 0 |
| PAK2 | Q13177 | 238904.53 | 871666.1 |
| PALD1 | Q9ULE6 | 0 | 0 |
| PALLD | Q8WX93-3 | 120877.78 | 0 |
| PALLD | Q8WX93 | 79921.586 | 95448.12 |
| PALLD | Q8WX93-9 | 66824.94 | 69678.52 |
| PALM | O75781-2 | 0 | 0 |
| PALM2 | Q8IXS6-2 | 227157.36 | 52767.75 |
| PALMD | Q9NP74-2 | 127871.58 | 87041.6 |
| PAN2 | Q504Q3-2 | 0 | 0 |
| PANK2 | Q9BZ23-3 | 0 | 0 |
| PANK4 | Q9NVE7 | 88500.79 | 0 |
| PANX1 | Q96RD7-2 | 0 | 0 |
| PANX3 | Q96QZ0 | 0 | 0 |
| PAPOLA | P51003 | 0 | 0 |
| PAPSS1 | O43252 | 161751.47 | 0 |
| PAPSS2 | O95340-2 | 0 | 0 |
| PARD3 | Q8TEW0-2 | 0 | 0 |
| PARK7 | Q99497 | 2103110.5 | 3412567.2 |
| PARL | Q9H300-2 | 0 | 0 |
| PARN | O95453-2 | 0 | 0 |
| PARP1 | P09874 | 445683.84 | 724923 |
| PARP2 | Q9UGN5-2 | 0 | 0 |
| PARS2 | Q7L3T8 | 0 | 0 |
| PARVA | Q9NVD7 | 68557.586 | 0 |
| PATZ1 | Q9HBE1-2 | 0 | 0 |
| PAXBP1 | Q9Y5B6-2 | 0 | 0 |
| PAXX | Q9BUH6 | 0 | 0 |
| PBDC1 | Q9BVG4 | 0 | 0 |
| PBRM1 | Q86U86-2 | 0 | 0 |
| PBX1 | P40424-2 | 0 | 0 |
| PBX2 | P40425 | 0 | 0 |
| PBXIP1 | Q96AQ6 | 437838.361 | 602353.277 |
| PC | P11498 | 0 | 0 |
| PCBD1 | P61457 | 77777.08 | 0 |
| PCBD2 | Q9H0N5 | 0 | 0 |
| PCBP1 | Q15365 | 859839.06 | 1128093.935 |
| PCBP2 | Q15366-2 | 409811.8 | 639321.4 |
| PCBP2 | Q15366-3 | 476552.49 | 711243.02 |
| PCBP3 | P57721-4 | 322415.347 | 556585.863 |
| PCBP3 | P57721-2 | 0 | 0 |
| PCBP4 | P57723 | 0 | 0 |

| Gene | ID | s4_44 | s4_45 |
| --- | --- | --- | --- |
| PCCA | P05165-2 | 89719.19 | 0 |
| PCCB | P05166 | 109265.32 | 0 |
| PCCB | P05166-2 | 0 | 0 |
| PCDH11X | Q9BZA7-6 | 0 | 0 |
| PCDH7 | O60245-2 | 0 | 0 |
| PCDHGA2 | Q9Y5H1 | 0 | 0 |
| PCDHGC3 | Q9UN70 | 0 | 0 |
| PCDHGC3 | Q9UN70-2 | 0 | 0 |
| PCF11 | O94913 | 0 | 0 |
| PCID2 | Q5JVF3-3 | 0 | 0 |
| PCID2 | Q5JVF3-2 | 0 | 0 |
| PCIF1 | Q9H4Z3 | 0 | 0 |
| PCK2 | Q16822-3 | 0 | 0 |
| PCM1 | Q15154-5 | 0 | 38662.438 |
| PCMT1 | P22061-2 | 542938.48 | 1042609.944 |
| PCNA | P12004 | 481786.28 | 478127.8 |
| PCNP | Q8WW12 | 0 | 0 |
| PCNP | Q8WW12-2 | 0 | 0 |
| PCNT | O95613-2 | 0 | 0 |
| PCNX2 | A6NKB5 | 0 | 0 |
| PCNX3 | Q9H6A9 | 0 | 0 |
| PCOLCE | Q15113 | 254887.5 | 421330.9 |
| PCYOX1 | Q9UHG3 | 272085.12 | 430442.8 |
| PCYOX1L | Q8NBM8 | 0 | 0 |
| PCYT1A | P49585 | 153820.52 | 0 |
| PCYT2 | Q99447-3 | 0 | 0 |
| PDAP1 | Q13442 | 0 | 0 |
| PDCD10 | Q9BUL8 | 0 | 0 |
| PDCD11 | Q14690 | 0 | 0 |
| PDCD4 | Q53EL6-2 | 568140.25 | 0 |
| PDCD5 | O14737 | 0 | 0 |
| PDCD6 | O75340 | 520775.38 | 0 |
| PDCD6 | O75340-2 | 0 | 0 |
| PDCD6IP | Q8WUM4-2 | 402972.15 | 467225.1 |
| PDCL3 | Q9H2J4 | 79358.88 | 0 |
| PDE12 | Q6L8Q7-2 | 136108.78 | 0 |
| PDE6D | O43924 | 0 | 0 |
| PDF | Q9HBH1 | 0 | 0 |
| PDGFRA | P16234 | 0 | 0 |
| PDGFRB | P09619 | 94074.81 | 0 |
| PDHA1 | P08559-4 | 764139.06 | 593806.94 |
| PDHA1 | P08559-2 | 0 | 0 |
| PDHB | P11177-2 | 230305.92 | 1722267.6 |

| Gene | ID | s4_44 | s4_45 |
| --- | --- | --- | --- |
| PDHX | O00330-3 | 0 | 0 |
| PDHX | O00330-2 | 0 | 0 |
| PDIA3 | P30101 | 2333857.76 | 2274656.8 |
| PDIA4 | P13667 | 902198.56 | 1569767.2 |
| PDIA5 | Q14554 | 0 | 0 |
| PDIA6 | Q15084-2 | 837422.11 | 1168847.756 |
| PDK1 | Q15118-2 | 0 | 0 |
| PDK2 | Q15119-2 | 0 | 0 |
| PDK4 | Q16654 | 0 | 0 |
| PDLIM1 | O00151 | 166809.7 | 0 |
| PDLIM2 | Q96JY6-5 | 0 | 0 |
| PDLIM3 | Q53GG5 | 2278072.09 | 2312431.77 |
| PDLIM3 | Q53GG5-2 | 2240515.6 | 2288437.88 |
| PDLIM4 | P50479 | 0 | 0 |
| PDLIM5 | Q96HC4 | 1715492.52 | 1413981.06 |
| PDLIM5 | Q96HC4-2 | 1612433.47 | 2226943.22 |
| PDLIM5 | Q96HC4-3 | 1734427.12 | 1429674.56 |
| PDLIM5 | Q96HC4-4 | 1612433.47 | 2226943.22 |
| PDLIM5 | Q96HC4-6 | 260540.97 | 229674.62 |
| PDLIM7 | Q9NR12-2 | 0 | 0 |
| PDLIM7 | Q9NR12-6 | 0 | 0 |
| PDLIM7 | Q9NR12-4 | 0 | 0 |
| PDP1 | Q9P0J1-2 | 77768.2 | 0 |
| PDPK1 | O15530-2 | 0 | 0 |
| PDPR | Q8NCN5 | 105252.945 | 0 |
| PDRG1 | Q9NUG6 | 0 | 0 |
| PDS5A | Q29RF7 | 38728.832 | 0 |
| PDS5B | Q9NTI5 | 89124.57 | 0 |
| PDS5B | Q9NTI5-2 | 0 | 0 |
| PDXDC1 | Q6P996-3 | 0 | 0 |
| PDXDC2P | Q6P474 | 0 | 0 |
| PDXK | O00764 | 0 | 0 |
| PDXK | O00764-2 | 0 | 0 |
| PDXP | Q96GD0 | 0 | 0 |
| PDZRN3 | Q9UPQ7 | 0 | 52266.17 |
| PEA15 | Q15121 | 185968.9 | 212223.64 |
| PEA15 | Q15121-2 | 0 | 0 |
| PEBP1 | P30086 | 786757.75 | 3936600.8 |
| PECAM1 | P16284-2 | 182530.8 | 0 |
| PEF1 | Q9UBV8 | 218124.2 | 0 |
| PEG10 | Q86TG7 | 99755.17 | 0 |
| PEG3 | Q9GZU2-2 | 0 | 0 |
| PELO | Q9BRX2 | 0 | 0 |

| Gene | ID | s4_44 | s4_45 |
| --- | --- | --- | --- |
| PELP1 | Q8IZL8 | 55095.055 | 48873.6 |
| PEPD | P12955-3 | 132546.92 | 0 |
| PERM1 | Q5SV97 | 0 | 0 |
| PERM1 | Q5SV97-3 | 0 | 0 |
| PERP | Q96FX8 | 0 | 0 |
| PES1 | O00541 | 0 | 0 |
| PET117 | Q6UWS5 | 0 | 0 |
| PEX11B | O96011-2 | 0 | 0 |
| PEX19 | P40855 | 0 | 0 |
| PEX5 | P50542-3 | 0 | 0 |
| PFAS | O15067 | 264476.03 | 0 |
| PFDN1 | O60925 | 0 | 0 |
| PFDN2 | Q9UHV9 | 356001.75 | 0 |
| PFDN4 | Q9NQP4 | 144407.11 | 250697.73 |
| PFDN5 | Q99471 | 0 | 0 |
| PFDN6 | O15212 | 0 | 0 |
| PFKFB1 | P16118-2 | 0 | 0 |
| PFKL | P17858 | 188563.2 | 430774.2 |
| PFKM | P08237-3 | 974762.56 | 1455832.5 |
| PFKM | P08237-2 | 55889.996 | 37863.74 |
| PFKP | Q01813 | 141945.97 | 0 |
| PFN1 | P07737 | 4553076.42 | 8029597.25 |
| PFN2 | P35080 | 329278.75 | 494831.97 |
| PFN2 | P35080-2 | 368813.196 | 544419.7 |
| PGAM1 | P18669 | 700265.5 | 1374001.1 |
| PGAM2 | P15259 | 1774896 | 1554511.4 |
| PGAM5 | Q96HS1 | 0 | 0 |
| PGAM5 | Q96HS1-2 | 0 | 0 |
| PGAP1 | Q75T13-2 | 0 | 0 |
| PGAP1 | Q75T13 | 0 | 0 |
| PGD | P52209-2 | 839060.8 | 471880.22 |
| PGK1 | P00558 | 3444960.985 | 7263960.844 |
| PGK1 | P00558-2 | 0 | 0 |
| PGK2 | P07205 | 645035.1 | 1607266.9 |
| PGLS | O95336 | 462437.38 | 0 |
| PGLYRP2 | Q96PD5-2 | 0 | 0 |
| PGM1 | P36871 | 445603.12 | 584974.94 |
| PGM1 | P36871-2 | 444930.6 | 584950.56 |
| PGM2 | Q96G03 | 181902.2 | 0 |
| PGM3 | O95394-4 | 148490.66 | 0 |
| PGM3 | O95394-3 | 0 | 0 |
| PGM5 | Q15124 | 171802.73 | 212019.69 |
| PGM5 | Q15124-2 | 0 | 0 |

| Gene | ID | s4_44 | s4_45 |
|---|---|---|---|
| PGP | A6NDG6 | 154424.3 | 0 |
| PGPEP1 | Q9NXJ5 | 0 | 0 |
| PGRMC1 | O00264 | 0 | 0 |
| PGRMC2 | O15173-2 | 68900.04 | 0 |
| PHACTR4 | Q8IZ21-2 | 0 | 0 |
| PHAX | Q9H814 | 0 | 0 |
| PHB | P35232 | 455776.343 | 285373.67 |
| PHB2 | Q99623 | 243292.77 | 255166.58 |
| PHC1 | P78364 | 0 | 0 |
| PHC2 | Q8IXK0-2 | 0 | 0 |
| PHF10 | Q8WUB8-2 | 0 | 0 |
| PHF14 | O94880 | 0 | 0 |
| PHF2 | O75151 | 0 | 0 |
| PHF20L1 | A8MW92-2 | 0 | 0 |
| PHF21A | Q96BD5-2 | 0 | 0 |
| PHF23 | Q9BUL5-4 | 0 | 0 |
| PHF3 | Q92576-2 | 0 | 0 |
| PHF5A | Q7RTV0 | 0 | 0 |
| PHF6 | Q8IWS0-3 | 0 | 0 |
| PHF8 | Q9UPP1-2 | 0 | 0 |
| PHGDH | O43175 | 404027.61 | 435906.486 |
| PHIP | Q8WWQ0 | 0 | 0 |
| PHKA1 | P46020-2 | 0 | 0 |
| PHKA2 | P46019 | 0 | 0 |
| PHKB | Q93100-3 | 0 | 0 |
| PHKG1 | Q16816-2 | 0 | 0 |
| PHLDB1 | Q86UU1-2 | 0 | 0 |
| PHLDB2 | Q86SQ0-2 | 0 | 0 |
| PHLDB2 | Q86SQ0 | 0 | 0 |
| PHPT1 | Q9NRX4 | 220132.67 | 566556.7 |
| PHPT1 | Q9NRX4-2 | 0 | 0 |
| PHYHD1 | Q5SRE7-3 | 0 | 0 |
| PHYKPL | Q8IUZ5-3 | 0 | 0 |
| PI16 | Q6UXB8-2 | 0 | 0 |
| PI4KB | Q9UBF8-2 | 0 | 0 |
| PIAS1 | O75925-2 | 0 | 0 |
| PIAS2 | O75928-2 | 0 | 0 |
| PICALM | Q13492-2 | 437562.37 | 365145.375 |
| PIEZO2 | Q9H5I5-2 | 0 | 0 |
| PIGK | Q92643 | 0 | 0 |
| PIGN | O95427 | 0 | 0 |
| PIGQ | Q9BRB3-2 | 0 | 0 |
| PIGR | P01833 | 0 | 0 |

| Gene | ID | s4_44 | s4_45 |
| --- | --- | --- | --- |
| PIGS | Q96S52-2 | 40426.23 | 0 |
| PIGT | Q969N2-2 | 0 | 0 |
| PIGT | Q969N2-5 | 0 | 0 |
| PIGU | Q9H490-2 | 0 | 0 |
| PIGW | Q7Z7B1 | 0 | 0 |
| PIGX | Q8TBF5-2 | 0 | 0 |
| PIH1D1 | Q9NWS0 | 0 | 0 |
| PIK3R1 | P27986-4 | 0 | 0 |
| PIK3R4 | Q99570 | 0 | 0 |
| PIN1 | Q13526 | 360204.56 | 617591 |
| PIN4 | Q9Y237-2 | 252318.4 | 0 |
| PIP | P12273 | 0 | 0 |
| PIP4K2A | P48426-2 | 121169.03 | 0 |
| PIP4K2B | P78356 | 0 | 0 |
| PIP4K2C | Q8TBX8-3 | 68127.98 | 0 |
| PIP5K1A | Q99755-4 | 0 | 0 |
| PIPSL | A2A3N6 | 0 | 0 |
| PIR | O00625 | 0 | 0 |
| PITHD1 | Q9GZP4-2 | 0 | 0 |
| PITPNA | Q00169 | 306346.16 | 0 |
| PITPNB | P48739-3 | 316865.75 | 0 |
| PITPNB | P48739-2 | 0 | 0 |
| PITRM1 | Q5JRX3-2 | 155653.66 | 0 |
| PITX1 | P78337 | 0 | 0 |
| PITX2 | Q99697-2 | 0 | 0 |
| PITX3 | O75364 | 0 | 0 |
| PJA2 | O43164-2 | 0 | 0 |
| PKD2 | Q13563-3 | 0 | 0 |
| PKHD1L1 | Q86WI1 | 0 | 0 |
| PKIA | P61925 | 0 | 0 |
| PKLR | P30613-2 | 0 | 0 |
| PKLR | P30613 | 0 | 0 |
| PKM | P14618 | 11109293.06 | 11957444.23 |
| PKM | P14618-2 | 9362050.52 | 9904368.7 |
| PKN1 | Q16512-2 | 0 | 0 |
| PKN2 | Q16513-2 | 0 | 0 |
| PKNOX1 | P55347-2 | 0 | 0 |
| PKNOX2 | Q96KN3 | 0 | 0 |
| PKP1 | Q13835-2 | 0 | 0 |
| PKP2 | Q99959-2 | 0 | 0 |
| PKP3 | Q9Y446-2 | 0 | 0 |
| PLA2G15 | Q8NCC3 | 0 | 0 |
| PLA2G4B | P0C869-6 | 0 | 0 |

| Gene | ID | s4_44 | s4_45 |
| --- | --- | --- | --- |
| PLA2G4D | Q86XP0 | 0 | 0 |
| PLAA | Q9Y263 | 192556.12 | 0 |
| PLAG1 | Q6DJT9-2 | 0 | 0 |
| PLAG1 | Q6DJT9 | 0 | 0 |
| PLBD1 | Q6P4A8 | 0 | 0 |
| PLCB3 | Q01970-2 | 0 | 0 |
| PLCD1 | P51178 | 0 | 0 |
| PLCD4 | Q9BRC7 | 153245.7 | 0 |
| PLCD4 | Q9BRC7-2 | 0 | 0 |
| PLCG1 | P19174-2 | 0 | 0 |
| PLCG2 | P16885 | 0 | 0 |
| PLCL1 | Q15111 | 0 | 0 |
| PLD2 | O14939-3 | 0 | 0 |
| PLD3 | Q8IV08 | 0 | 0 |
| PLEC | Q15149-6 | 477513.66 | 391775.66 |
| PLEC | Q15149-3 | 364249.16 | 380899.645 |
| PLEC | Q15149-9 | 364091.34 | 380699.415 |
| PLEK | P08567 | 0 | 0 |
| PLEKHA2 | Q9HB19 | 0 | 0 |
| PLEKHA5 | Q9HAU0-2 | 0 | 0 |
| PLEKHO2 | Q8TD55 | 0 | 0 |
| PLG | P00747 | 192440.81 | 0 |
| PLGRKT | Q9HBL7 | 0 | 0 |
| PLIN1 | O60240 | 0 | 0 |
| PLIN2 | Q99541 | 0 | 0 |
| PLIN3 | O60664-4 | 376181.62 | 727839.94 |
| PLIN3 | O60664-3 | 0 | 0 |
| PLIN4 | Q96Q06-2 | 0 | 0 |
| PLIN5 | Q00G26 | 0 | 0 |
| PLK1 | P53350 | 0 | 0 |
| PLN | P26678 | 0 | 0 |
| PLOD1 | Q02809-2 | 230138.1 | 440397.06 |
| PLOD2 | O00469-2 | 0 | 0 |
| PLOD3 | O60568 | 191200.77 | 0 |
| PLP2 | Q04941 | 0 | 0 |
| PLPBP | O94903 | 104832.5 | 0 |
| PLPP1 | O14494-2 | 0 | 0 |
| PLPP3 | O14495 | 0 | 0 |
| PLRG1 | O43660 | 0 | 0 |
| PLRG1 | O43660-2 | 0 | 0 |
| PLS3 | P13797 | 352247.8 | 335805.34 |
| PLS3 | P13797-2 | 0 | 0 |
| PLSCR1 | O15162-2 | 0 | 0 |

| Gene | ID | s4_44 | s4_45 |
| --- | --- | --- | --- |
| PLSCR3 | Q9NRY6 | 0 | 0 |
| PLTP | P55058-2 | 0 | 0 |
| PLVAP | Q9BX97 | 0 | 0 |
| PLXDC2 | Q6UX71 | 0 | 0 |
| PLXDC2 | Q6UX71-2 | 0 | 0 |
| PLXNA4 | Q9HCM2 | 0 | 0 |
| PLXNB2 | O15031 | 96157.09 | 0 |
| PLXNC1 | O60486 | 0 | 0 |
| PLXND1 | Q9Y4D7 | 0 | 0 |
| PM20D2 | Q8IYS1 | 101620.23 | 0 |
| PMEL | P40967-2 | 0 | 0 |
| PMF1 | Q6P1K2-3 | 0 | 0 |
| PMF1 | Q6P1K2-4 | 0 | 0 |
| PML | P29590 | 81011.44 | 0 |
| PML | P29590-11 | 82451.78 | 0 |
| PMM2 | O15305-2 | 0 | 0 |
| PMPCA | Q10713 | 0 | 0 |
| PMPCB | O75439 | 145341.44 | 0 |
| PMS1 | P54277-2 | 0 | 0 |
| PMVK | Q15126 | 112662.305 | 0 |
| PNKD | Q8N490-2 | 0 | 0 |
| PNKP | Q96T60 | 0 | 0 |
| PNN | Q9H307 | 0 | 0 |
| PNO1 | Q9NRX1 | 0 | 0 |
| PNP | P00491 | 270411.6 | 264719.72 |
| PNPLA6 | Q8IY17-2 | 0 | 0 |
| PNPO | Q9NVS9-3 | 0 | 0 |
| PNPT1 | Q8TCS8 | 99226.72 | 0 |
| PODXL | O00592-2 | 0 | 0 |
| POF1B | Q8WVV4-1 | 0 | 0 |
| POFUT1 | Q9H488 | 181438.4 | 0 |
| POFUT1 | Q9H488-2 | 0 | 0 |
| POFUT2 | Q9Y2G5 | 0 | 0 |
| POGLUT1 | Q8NBL1 | 0 | 0 |
| POGLUT2 | Q6UW63 | 0 | 0 |
| POGLUT3 | Q7Z4H8 | 244545.5 | 491542.8 |
| POGZ | Q7Z3K3-2 | 45179.547 | 40464.195 |
| POLA1 | P09884 | 0 | 0 |
| POLA2 | Q14181 | 0 | 0 |
| POLB | P06746 | 0 | 0 |
| POLD1 | P28340 | 0 | 0 |
| POLD2 | P49005 | 0 | 0 |
| POLD3 | Q15054 | 0 | 0 |

| Gene | ID | s4_44 | s4_45 |
| --- | --- | --- | --- |
| POLDIP2 | Q9Y2S7 | 0 | 0 |
| POLDIP3 | Q9BY77-2 | 0 | 56726.758 |
| POLE2 | P56282-2 | 0 | 0 |
| POLE3 | Q9NRF9 | 0 | 0 |
| POLI | Q9UNA4 | 0 | 0 |
| POLR1A | O95602 | 0 | 0 |
| POLR1C | O15160 | 0 | 0 |
| POLR1C | O15160-2 | 0 | 0 |
| POLR1E | Q9GZS1-1 | 0 | 0 |
| POLR1F | Q3B726 | 0 | 0 |
| POLR2A | P24928 | 0 | 0 |
| POLR2B | P30876 | 46637.87 | 0 |
| POLR2C | P19387 | 185287.422 | 55377.543 |
| POLR2D | O15514 | 0 | 0 |
| POLR2E | P19388 | 0 | 0 |
| POLR2G | P62487 | 0 | 0 |
| POLR2H | P52434 | 180914.445 | 0 |
| POLR2H | P52434-4 | 0 | 0 |
| POLR2I | P36954 | 0 | 0 |
| POLR2J | P52435 | 0 | 0 |
| POLR2K | P53803 | 0 | 0 |
| POLR2M | P0CAP2-3 | 0 | 0 |
| POLR2M | Q6EEV4-2 | 0 | 0 |
| POLR2M | P0CAP2-2 | 0 | 0 |
| POLR3A | O14802 | 0 | 0 |
| POLR3B | Q9NW08-2 | 0 | 0 |
| POLR3C | Q9BUI4 | 0 | 0 |
| POLR3D | P05423 | 0 | 0 |
| POM121B | A6NF01 | 0 | 0 |
| POMGNT1 | Q8WZA1-2 | 0 | 0 |
| POMGNT2 | Q8NAT1 | 0 | 0 |
| POMK | Q9H5K3 | 0 | 0 |
| POMT1 | Q9Y6A1-2 | 0 | 0 |
| PON1 | P27169 | 0 | 0 |
| PON2 | Q15165-1 | 0 | 0 |
| POR | P16435 | 95674.055 | 0 |
| POSTN | Q15063 | 4171345.8 | 5722573.5 |
| POSTN | Q15063-3 | 1492476.8 | 1294270.2 |
| POTEE | Q6S8J3 | 77899351.14 | 143416613.4 |
| POTEF | A5A3E0 | 11588210.5 | 88573575.75 |
| POTEI | P0CG38 | 668957.2 | 2234839.8 |
| POTEJ | P0CG39 | 284001.08 | 2088612.5 |
| POTEKP | Q9BYX7 | 8179610.9 | 78136831.1 |

| Gene | ID | s4_44 | s4_45 |
|---|---|---|---|
| POU2F1 | P14859-2 | 0 | 0 |
| PPA1 | Q15181 | 310273.56 | 414031.22 |
| PPA2 | Q9H2U2-2 | 0 | 0 |
| PPAN | Q9NQ55-2 | 0 | 0 |
| PPAT | Q06203 | 0 | 0 |
| PPCS | Q9HAB8-2 | 0 | 0 |
| PPDPF | Q9H3Y8-2 | 0 | 0 |
| PPDPF | Q9H3Y8 | 0 | 0 |
| PPFIA1 | Q13136-2 | 0 | 0 |
| PPFIA3 | O75145-2 | 0 | 0 |
| PPFIA4 | O75335 | 0 | 0 |
| PPFIBP1 | Q86W92-2 | 54711.363 | 44960.613 |
| PPFIBP2 | Q8ND30-2 | 0 | 0 |
| PPHLN1 | Q8NEY8-2 | 0 | 0 |
| PPIA | P62937 | 2784421.41 | 8013955.363 |
| PPIAL4C | A0A0B4J2A2 | 0 | 1366965.5 |
| PPIB | P23284 | 0 | 0 |
| PPIC | P45877 | 0 | 0 |
| PPID | Q08752 | 160357.8 | 0 |
| PPIE | Q9UNP9-2 | 134105.92 | 0 |
| PPIF | P30405 | 0 | 0 |
| PPIF | P30405-2 | 0 | 0 |
| PPIG | Q13427-2 | 0 | 0 |
| PPIH | O43447 | 0 | 0 |
| PPIH | O43447-2 | 0 | 0 |
| PPIL1 | Q9Y3C6 | 0 | 0 |
| PPIL2 | Q13356-2 | 0 | 0 |
| PPIL2 | Q13356 | 0 | 0 |
| PPIL3 | Q9H2H8 | 161612.77 | 0 |
| PPIL3 | Q9H2H8-2 | 0 | 0 |
| PPIL4 | Q8WUA2 | 156732.02 | 0 |
| PPIP5K2 | O43314-2 | 0 | 0 |
| PPL | O60437 | 0 | 0 |
| PPM1A | P35813-3 | 0 | 0 |
| PPM1B | O75688-2 | 0 | 0 |
| PPM1F | P49593 | 178719.14 | 0 |
| PPM1G | O15355 | 0 | 0 |
| PPME1 | Q9Y570-4 | 377776.5 | 0 |
| PPME1 | Q9Y570-2 | 0 | 0 |
| PPP1CA | P62136 | 642403.8 | 483982.9 |
| PPP1CB | P62140 | 764944.24 | 762072.955 |
| PPP1CC | P36873-2 | 681461.393 | 556970.308 |
| PPP1R10 | Q96QC0 | 0 | 0 |

| Gene | ID | s4_44 | s4_45 |
| --- | --- | --- | --- |
| PPP1R11 | O60927 | 0 | 0 |
| PPP1R12A | O14974 | 47158.66 | 53468.56 |
| PPP1R12B | O60237-6 | 466143.8 | 59393.58 |
| PPP1R12C | Q9BZL4-4 | 0 | 0 |
| PPP1R14A | Q96A00-2 | 0 | 0 |
| PPP1R14B | Q96C90 | 746716.1 | 0 |
| PPP1R14C | Q8TAE6 | 0 | 0 |
| PPP1R18 | Q6NYC8 | 0 | 0 |
| PPP1R2 | P41236 | 0 | 0 |
| PPP1R21 | Q6ZMI0 | 0 | 0 |
| PPP1R27 | Q86WC6 | 0 | 0 |
| PPP1R3A | Q16821 | 0 | 0 |
| PPP1R7 | Q15435 | 187220.83 | 336296.7 |
| PPP1R7 | Q15435-2 | 0 | 0 |
| PPP1R8 | Q12972 | 164399.42 | 0 |
| PPP1R8 | Q12972-2 | 0 | 0 |
| PPP1R9B | Q96SB3 | 0 | 0 |
| PPP2CA | P67775 | 655692.06 | 855737.5 |
| PPP2CB | P62714 | 655692.06 | 855737.5 |
| PPP2R1A | P30153 | 678136.24 | 1114356 |
| PPP2R2A | P63151 | 270237.13 | 48983.387 |
| PPP2R2A | P63151-2 | 0 | 0 |
| PPP2R5A | Q15172 | 0 | 0 |
| PPP2R5C | Q13362-4 | 0 | 0 |
| PPP2R5D | Q14738-2 | 0 | 0 |
| PPP2R5E | Q16537-2 | 0 | 0 |
| PPP3CA | Q08209 | 0 | 0 |
| PPP3CB | P16298-4 | 0 | 0 |
| PPP3CB | P16298-2 | 0 | 0 |
| PPP3R1 | P63098 | 256884.4 | 0 |
| PPP4C | P60510 | 186652.05 | 366165.84 |
| PPP4R1 | Q8TF05-2 | 0 | 0 |
| PPP4R2 | Q9NY27 | 0 | 0 |
| PPP4R3A | Q6IN85-2 | 0 | 0 |
| PPP5C | P53041 | 197137 | 385224.1 |
| PPP6C | O00743-3 | 0 | 0 |
| PPP6R1 | Q9UPN7 | 60490.566 | 0 |
| PPP6R3 | Q5H9R7-2 | 0 | 0 |
| PPT1 | P50897 | 0 | 0 |
| PPTC7 | Q8NI37 | 0 | 0 |
| PPWD1 | Q96BP3 | 0 | 0 |
| PQBP1 | O60828-2 | 0 | 0 |
| PRAF2 | O60831 | 0 | 0 |

| Gene | ID | s4_44 | s4_45 |
| --- | --- | --- | --- |
| PRAMEF14 | Q5SWL7 | 0 | 0 |
| PRCC | Q92733 | 0 | 0 |
| PRCP | P42785-2 | 249346.7 | 0 |
| PRDM11 | Q9NQV5-2 | 0 | 0 |
| PRDM16 | Q9HAZ2-2 | 0 | 0 |
| PRDX1 | Q06830 | 511493.25 | 641786.9 |
| PRDX2 | P32119 | 2723685.027 | 3591025 |
| PRDX3 | P30048 | 795192.56 | 2036071.4 |
| PRDX3 | P30048-2 | 85879.734 | 0 |
| PRDX4 | Q13162 | 233386.39 | 2396751 |
| PRDX5 | P30044-2 | 545996.44 | 1163426.5 |
| PRDX6 | P30041 | 11858130.32 | 12320919.7 |
| PREB | Q9HCU5 | 0 | 0 |
| PRELP | P51888 | 0 | 44506.156 |
| PREP | P48147 | 411332.53 | 553590.8 |
| PREPL | Q4J6C6-4 | 396260.5 | 0 |
| PREX1 | Q8TCU6-3 | 0 | 0 |
| PRG2 | P13727 | 0 | 0 |
| PRH1 | P02810 | 0 | 0 |
| PRIM1 | P49642 | 0 | 0 |
| PRKAA1 | Q13131-2 | 88974.31 | 0 |
| PRKAA2 | P54646 | 131423.91 | 0 |
| PRKAB1 | Q9Y478 | 0 | 0 |
| PRKAB2 | O43741 | 123007.1 | 0 |
| PRKACA | P17612-2 | 503200.84 | 400318.03 |
| PRKACB | P22694-2 | 138839.61 | 0 |
| PRKAG1 | P54619-3 | 119494.72 | 0 |
| PRKAG1 | P54619-2 | 0 | 0 |
| PRKAG3 | Q9UGI9-2 | 0 | 0 |
| PRKAR1A | P10644 | 1579182.31 | 1170666.75 |
| PRKAR1B | P31321 | 250793.33 | 0 |
| PRKAR2A | P13861-2 | 193512.236 | 276977.404 |
| PRKAR2B | P31323 | 0 | 0 |
| PRKCA | P17252 | 0 | 0 |
| PRKCD | Q05655 | 0 | 0 |
| PRKCE | Q02156 | 0 | 0 |
| PRKCI | P41743 | 0 | 0 |
| PRKCQ | Q04759-2 | 0 | 0 |
| PRKCSH | P14314-2 | 139301.81 | 605154.75 |
| PRKD2 | Q9BZL6-2 | 0 | 0 |
| PRKDC | P78527 | 437267.267 | 621558.842 |
| PRKG1 | Q13976 | 134019.36 | 0 |
| PRKRA | O75569-2 | 91101.82 | 0 |

| Gene | ID | s4_44 | s4_45 |
|---|---|---|---|
| PRMT1 | Q99873-3 | 283522.2 | 470406.7 |
| PRMT5 | O14744-5 | 173707.89 | 0 |
| PRMT5 | O14744-2 | 0 | 0 |
| PRMT6 | Q96LA8 | 0 | 0 |
| PRNP | P04156 | 0 | 0 |
| PROB1 | E7EW31 | 87543.45 | 106920.36 |
| PROC | P04070-2 | 0 | 0 |
| PROCR | Q9UNN8 | 149771.1 | 0 |
| PROM1 | O43490-2 | 0 | 0 |
| PROS1 | P07225 | 0 | 0 |
| PRPF18 | Q99633 | 0 | 0 |
| PRPF19 | Q9UMS4 | 660268.69 | 676389.55 |
| PRPF3 | O43395 | 0 | 0 |
| PRPF31 | Q8WWY3 | 246889.69 | 0 |
| PRPF38A | Q8NAV1 | 0 | 0 |
| PRPF38B | Q5VTL8-2 | 0 | 0 |
| PRPF39 | Q86UA1 | 0 | 0 |
| PRPF4 | O43172-2 | 0 | 0 |
| PRPF40A | O75400-2 | 0 | 0 |
| PRPF40A | O75400 | 0 | 69128.87 |
| PRPF4B | Q13523 | 0 | 0 |
| PRPF6 | O94906-2 | 0 | 0 |
| PRPF8 | Q6P2Q9 | 314931.203 | 40166.71 |
| PRPH | P41219-2 | 4016454.6 | 3956469.25 |
| PRPS1 | P60891 | 142993.86 | 200814.94 |
| PRPS2 | P11908-2 | 83998.445 | 257723.77 |
| PRPSAP1 | Q14558-2 | 0 | 0 |
| PRPSAP2 | O60256-2 | 0 | 0 |
| PRR12 | Q9ULL5 | 0 | 0 |
| PRR12 | Q9ULL5-2 | 0 | 0 |
| PRR25 | Q96S07 | 0 | 0 |
| PRR32 | B1ATL7 | 0 | 0 |
| PRR33 | A8MZF0 | 0 | 0 |
| PRR4 | Q16378 | 0 | 0 |
| PRRC1 | Q96M27-2 | 44471.375 | 56671.9 |
| PRRC2A | P48634-2 | 0 | 0 |
| PRRC2B | Q5JSZ5-5 | 0 | 0 |
| PRRC2C | Q9Y520-3 | 32654.584 | 40562.42 |
| PRRC2C | Q9Y520-2 | 0 | 0 |
| PRRX1 | P54821-2 | 0 | 0 |
| PRRX2 | Q99811 | 0 | 0 |
| PRSS1 | P07477 | 0 | 0 |
| PRSS3 | P35030-2 | 0 | 0 |

| Gene | ID | s4_44 | s4_45 |
| --- | --- | --- | --- |
| PRTFDC1 | Q9NRG1 | 0 | 0 |
| PRTG | Q2VWP7 | 0 | 0 |
| PRTN3 | P24158 | 0 | 0 |
| PRUNE1 | Q86TP1-2 | 94158.414 | 0 |
| PRX | Q9BXM0-3 | 0 | 0 |
| PRXL2A | Q9BRX8-2 | 483873.98 | 461476.93 |
| PRXL2B | Q8TBF2-2 | 0 | 0 |
| PSAP | P07602-2 | 0 | 0 |
| PSAT1 | Q9Y617 | 234949.1 | 0 |
| PSAT1 | Q9Y617-2 | 0 | 0 |
| PSEN1 | P49768-2 | 0 | 0 |
| PSIP1 | O75475 | 609906.94 | 425128.88 |
| PSMA1 | P25786-2 | 322896.34 | 0 |
| PSMA2 | P25787 | 915802.967 | 685483.118 |
| PSMA3 | P25788-2 | 0 | 0 |
| PSMA4 | P25789 | 685855.784 | 370375.75 |
| PSMA5 | P28066 | 612981.7 | 1080200.6 |
| PSMA6 | P60900 | 1229204.6 | 585999.1 |
| PSMA6 | P60900-2 | 0 | 0 |
| PSMA7 | O14818 | 499581.66 | 844545.25 |
| PSMB1 | P20618 | 186752.98 | 585263.94 |
| PSMB10 | P40306 | 0 | 0 |
| PSMB2 | P49721 | 551388.94 | 0 |
| PSMB3 | P49720 | 869320.983 | 681739.145 |
| PSMB4 | P28070 | 547243.25 | 755144 |
| PSMB5 | P28074 | 530752.44 | 619028.18 |
| PSMB5 | P28074-3 | 0 | 0 |
| PSMB6 | P28072 | 340442.75 | 0 |
| PSMB7 | Q99436 | 287896.97 | 490850.97 |
| PSMB8 | P28062 | 0 | 0 |
| PSMC1 | P62191 | 405809.168 | 415641.3 |
| PSMC2 | P35998 | 560213.09 | 596636.53 |
| PSMC3 | P17980 | 440239.84 | 442869.88 |
| PSMC4 | P43686 | 391226.12 | 517097.734 |
| PSMC4 | P43686-2 | 0 | 0 |
| PSMC5 | P62195 | 281091.94 | 288349.88 |
| PSMC5 | P62195-2 | 53689.586 | 43874.617 |
| PSMC6 | P62333 | 294465.22 | 579275.8 |
| PSMD1 | Q99460-2 | 300650.4 | 396521.53 |
| PSMD10 | O75832 | 338512.03 | 303623.66 |
| PSMD11 | O00231 | 165368.19 | 488355.22 |
| PSMD11 | O00231-2 | 0 | 0 |
| PSMD12 | O00232 | 287406.4 | 0 |

| Gene | ID | s4_44 | s4_45 |
| --- | --- | --- | --- |
| PSMD12 | O00232-2 | 0 | 0 |
| PSMD13 | Q9UNM6 | 124953.21 | 304918.12 |
| PSMD14 | O00487 | 497969.2 | 0 |
| PSMD2 | Q13200 | 563977.4 | 36788.55 |
| PSMD3 | O43242 | 138353.66 | 0 |
| PSMD4 | P55036 | 486945.8 | 803243.9 |
| PSMD5 | Q16401 | 328334.8 | 414691.75 |
| PSMD5 | Q16401-2 | 0 | 0 |
| PSMD6 | Q15008 | 131988.25 | 0 |
| PSMD6 | Q15008-4 | 0 | 0 |
| PSMD7 | P51665 | 357119.38 | 0 |
| PSMD8 | P48556 | 395171.6 | 0 |
| PSMD9 | O00233 | 0 | 0 |
| PSME1 | Q06323 | 380417.16 | 931338.06 |
| PSME2 | Q9UL46 | 327112.2 | 330544.12 |
| PSME3 | P61289-2 | 0 | 0 |
| PSME3IP1 | Q9GZU8 | 0 | 0 |
| PSMF1 | Q92530 | 167296.076 | 60305.035 |
| PSMG1 | O95456-2 | 0 | 0 |
| PSMG3 | Q9BT73 | 0 | 0 |
| PSMG4 | Q5JS54-2 | 0 | 0 |
| PSPC1 | Q8WXF1 | 67315.71 | 81049.34 |
| PSPC1 | Q8WXF1-2 | 0 | 0 |
| PSPH | P78330 | 0 | 0 |
| PSRC1 | Q6PGN9-2 | 0 | 0 |
| PTBP1 | P26599-2 | 1582018.28 | 1424815.13 |
| PTBP2 | Q9UKA9-2 | 164903.38 | 0 |
| PTBP3 | O95758-1 | 0 | 0 |
| PTCD3 | Q96EY7 | 0 | 0 |
| PTDSS1 | P48651 | 0 | 0 |
| PTDSS2 | Q9BVG9 | 0 | 0 |
| PTER | Q96BW5-2 | 80545.22 | 0 |
| PTGDS | P41222 | 0 | 0 |
| PTGES2 | Q9H7Z7 | 159688.72 | 0 |
| PTGES3 | Q15185-4 | 0 | 0 |
| PTGES3 | Q15185-2 | 0 | 0 |
| PTGFRN | Q9P2B2 | 66178.1 | 0 |
| PTGIS | Q16647 | 153986.11 | 0 |
| PTGR1 | Q14914 | 430387.6 | 280985.25 |
| PTGR2 | Q8N8N7 | 0 | 0 |
| PTK2 | Q05397-5 | 0 | 0 |
| PTK2 | Q05397-2 | 0 | 0 |
| PTK7 | Q13308-6 | 157104.28 | 0 |

| Gene | ID | s4_44 | s4_45 |
| --- | --- | --- | --- |
| PTK7 | Q13308-4 | 0 | 0 |
| PTMA | P06454-2 | 0 | 0 |
| PTMS | P20962 | 0 | 0 |
| PTN | P21246 | 0 | 0 |
| PTP4A2 | Q12974-3 | 0 | 0 |
| PTPA | Q15257-2 | 117651.2 | 0 |
| PTPN1 | P18031 | 0 | 0 |
| PTPN11 | Q06124-1 | 392435.16 | 0 |
| PTPN12 | Q05209 | 0 | 0 |
| PTPN12 | Q05209-2 | 0 | 33656.86 |
| PTPN21 | Q16825 | 0 | 0 |
| PTPN23 | Q9H3S7 | 36985.285 | 36029.242 |
| PTPN6 | P29350-2 | 0 | 0 |
| PTPN6 | P29350-3 | 0 | 0 |
| PTPN9 | P43378 | 0 | 0 |
| PTPRA | P18433-6 | 0 | 0 |
| PTPRD | P23468-2 | 104529.82 | 0 |
| PTPRF | P10586-2 | 0 | 0 |
| PTPRS | Q13332-2 | 0 | 0 |
| PTRH2 | Q9Y3E5 | 0 | 0 |
| PTRHD1 | Q6GMV3 | 85700.086 | 0 |
| PTX3 | P26022 | 0 | 0 |
| PUDP | Q08623 | 137513.36 | 0 |
| PUDP | Q08623-2 | 0 | 0 |
| PUF60 | Q9UHX1-2 | 471158.18 | 268971.97 |
| PUF60 | Q9UHX1-6 | 484067.05 | 268971.97 |
| PUM1 | Q14671-2 | 0 | 0 |
| PUM1 | Q14671-4 | 0 | 0 |
| PUM2 | Q8TB72-2 | 0 | 0 |
| PUM3 | Q15397 | 0 | 0 |
| PURA | Q00577 | 186325.22 | 0 |
| PURB | Q96QR8 | 509002.6 | 0 |
| PUS7 | Q96PZ0-2 | 0 | 0 |
| PVALB | P20472 | 0 | 0 |
| PWP1 | Q13610 | 0 | 0 |
| PWP2 | Q15269 | 0 | 0 |
| PWWP3A | Q2TAK8-3 | 0 | 0 |
| PXDN | Q92626 | 132221.7 | 126688.073 |
| PXN | P49023-2 | 48549.023 | 24590.588 |
| PYCARD | Q9ULZ3-2 | 0 | 0 |
| PYCR1 | P32322 | 0 | 226136.8 |
| PYCR1 | P32322-2 | 0 | 0 |
| PYCR1 | P32322-3 | 0 | 0 |

| Gene | ID | s4_44 | s4_45 |
| --- | --- | --- | --- |
| PYCR2 | Q96C36 | 0 | 0 |
| PYCR3 | Q53H96-2 | 0 | 0 |
| PYGB | P11216 | 659345.5 | 1169848.1 |
| PYGL | P06737-2 | 454304.66 | 798745.1 |
| PYGM | P11217 | 1241361.01 | 1380349.42 |
| PYGO2 | Q9BRQ0 | 0 | 0 |
| PYM1 | Q9BRP8-2 | 0 | 0 |
| PZP | P20742 | 217194.3 | 246404.66 |
| QARS1 | P47897 | 88988.3 | 0 |
| QARS1 | P47897-2 | 0 | 0 |
| QDPR | P09417 | 189504.28 | 273195.94 |
| QKI | Q96PU8-6 | 65424.617 | 77895.57 |
| QKI | Q96PU8-3 | 0 | 0 |
| QPRT | Q15274 | 0 | 0 |
| QRICH1 | Q2TAL8 | 0 | 47412.465 |
| QRSL1 | Q9H0R6-2 | 0 | 0 |
| QSER1 | Q2KHR3-2 | 0 | 0 |
| QSOX1 | O00391-2 | 0 | 0 |
| QSOX2 | Q6ZRP7 | 0 | 0 |
| QTRT1 | Q9BXR0-2 | 0 | 0 |
| QTRT2 | Q9H974-2 | 0 | 0 |
| RAB10 | P61026 | 823446.44 | 0 |
| RAB11A | P62491 | 172152.77 | 0 |
| RAB11B | Q15907 | 491907.62 | 349043.84 |
| RAB11B | Q15907-2 | 0 | 0 |
| RAB11FIP5 | Q9BXF6 | 0 | 0 |
| RAB12 | Q6IQ22 | 0 | 0 |
| RAB13 | P51153 | 0 | 0 |
| RAB14 | P61106 | 147434.4 | 565785.94 |
| RAB18 | Q9NP72 | 184759.78 | 0 |
| RAB18 | Q9NP72-2 | 0 | 0 |
| RAB1A | P62820 | 1053328.9 | 986043.3 |
| RAB1B | Q9H0U4 | 944917.573 | 723780.8 |
| RAB1C | Q92928 | 673600.06 | 1706862.9 |
| RAB21 | Q9UL25 | 246633.23 | 0 |
| RAB22A | Q9UL26 | 0 | 0 |
| RAB23 | Q9ULC3 | 0 | 0 |
| RAB24 | Q969Q5 | 0 | 0 |
| RAB2A | P61019 | 502735.53 | 382306.47 |
| RAB2B | Q8WUD1 | 466415.78 | 0 |
| RAB31 | Q13636 | 0 | 0 |
| RAB32 | Q13637 | 0 | 0 |
| RAB34 | Q9BZG1 | 0 | 0 |

| Gene | ID | s4_44 | s4_45 |
|---|---|---|---|
| RAB34 | P0DI83 | 0 | 0 |
| RAB35 | Q15286 | 425585.84 | 0 |
| RAB3A | P20336 | 0 | 0 |
| RAB3B | P20337 | 0 | 0 |
| RAB3D | O95716 | 0 | 0 |
| RAB3GAP1 | Q15042-4 | 0 | 0 |
| RAB3GAP2 | Q9H2M9 | 0 | 0 |
| RAB3IL1 | Q8TBN0-2 | 0 | 0 |
| RAB43 | Q86YS6 | 0 | 0 |
| RAB4A | P20338 | 0 | 0 |
| RAB5A | P20339 | 211306.88 | 0 |
| RAB5A | P20339-2 | 0 | 0 |
| RAB5B | P61020 | 234955.97 | 220607.61 |
| RAB5B | P61020-2 | 0 | 0 |
| RAB5C | P51148-2 | 349675.72 | 0 |
| RAB6A | P20340 | 0 | 0 |
| RAB6A | P20340-2 | 0 | 0 |
| RAB7A | P51149 | 168907.34 | 559024.2 |
| RAB8A | P61006 | 0 | 0 |
| RAB8B | Q92930 | 0 | 0 |
| RAB9A | P51151 | 0 | 0 |
| RAB9B | Q9NP90 | 0 | 0 |
| RABEP1 | Q15276-2 | 140198.64 | 0 |
| RABEP2 | Q9H5N1-2 | 0 | 0 |
| RABGAP1 | Q9Y3P9 | 0 | 0 |
| RABGAP1 | Q9Y3P9-3 | 0 | 0 |
| RABGAP1L | Q5R372-2 | 0 | 0 |
| RABGGTA | Q92696 | 0 | 0 |
| RABIF | P47224 | 0 | 0 |
| RABL2A | Q9UBK7-2 | 0 | 0 |
| RABL3 | Q5HYI8 | 56557.77 | 55511.86 |
| RABL6 | Q3YEC7-2 | 0 | 0 |
| RABL6 | Q3YEC7 | 0 | 0 |
| RAC1 | P63000-2 | 0 | 0 |
| RACK1 | P63244 | 821318.17 | 704080.955 |
| RAD1 | O60671-2 | 0 | 0 |
| RAD21 | O60216 | 0 | 51397.18 |
| RAD23A | P54725 | 388597.94 | 0 |
| RAD23A | P54725-3 | 420601.12 | 0 |
| RAD23A | P54725-2 | 0 | 0 |
| RAD23B | P54727 | 1061889.6 | 1262834.6 |
| RAD23B | P54727-2 | 0 | 0 |
| RAD50 | Q92878-2 | 109002.8 | 0 |

| Gene | ID | s4_44 | s4_45 |
| --- | --- | ---: | ---: |
| RAE1 | P78406 | 95108.555 | 60551.46 |
| RAF1 | P04049-2 | 0 | 0 |
| RAI1 | Q7Z5J4-2 | 0 | 0 |
| RAI14 | Q9P0K7-2 | 66607.89 | 0 |
| RALA | P11233 | 135424.1 | 0 |
| RALB | P11234-2 | 132109.66 | 0 |
| RALGAPA1 | Q6GYQ0-2 | 0 | 0 |
| RALGAPB | Q86X10-2 | 0 | 0 |
| RALGAPB | Q86X10-3 | 0 | 0 |
| RALY | Q9UKM9 | 106679.972 | 518764.16 |
| RAN | P62826 | 1336257.49 | 1231066.3 |
| RANBP1 | P43487-2 | 117696.62 | 0 |
| RANBP2 | P49792 | 86445.6 | 92649.734 |
| RANBP3 | Q9H6Z4-2 | 38501.363 | 0 |
| RANBP6 | O60518 | 0 | 0 |
| RANBP9 | Q96S59-2 | 0 | 0 |
| RANGAP1 | P46060 | 0 | 0 |
| RAP1A | P62834 | 587109.75 | 498474.75 |
| RAP1B | P61224 | 606668.4 | 498474.75 |
| RAP1B | P61224-2 | 0 | 0 |
| RAP1GDS1 | P52306-5 | 69256.76 | 0 |
| RAP2A | P10114 | 0 | 0 |
| RAP2B | P61225 | 138843.31 | 0 |
| RAP2C | Q9Y3L5 | 170241.2 | 0 |
| RAPH1 | Q70E73 | 0 | 0 |
| RARG | P13631-2 | 0 | 0 |
| RARS1 | P54136 | 254500.19 | 402365.25 |
| RARS1 | P54136-2 | 0 | 0 |
| RASA1 | P20936 | 0 | 0 |
| RASA1 | P20936-2 | 0 | 0 |
| RASA2 | Q15283-2 | 0 | 0 |
| RASA4B | C9J798 | 0 | 0 |
| RASSF4 | Q9H2L5-4 | 0 | 0 |
| RAVER1 | Q8IY67-2 | 45228.652 | 55711.49 |
| RAVER2 | Q9HCJ3-2 | 0 | 0 |
| RAX2 | Q96IS3 | 0 | 0 |
| RBBP4 | Q09028-3 | 204595.47 | 0 |
| RBBP5 | Q15291 | 0 | 0 |
| RBBP5 | Q15291-2 | 0 | 0 |
| RBBP6 | Q7Z6E9-2 | 0 | 0 |
| RBBP7 | Q16576 | 160232.02 | 0 |
| RBBP7 | Q16576-2 | 0 | 0 |
| RBBP9 | O75884 | 0 | 0 |

| Gene | ID | s4_44 | s4_45 |
| --- | --- | --- | --- |
| RBFOX2 | O43251-6 | 121734.6 | 216759.14 |
| RBKS | Q9H477 | 0 | 0 |
| RBM10 | P98175-2 | 0 | 0 |
| RBM12 | Q9NTZ6 | 24747.217 | 36048.652 |
| RBM12B | Q8IXT5 | 0 | 41298.734 |
| RBM14 | Q96PK6 | 47738.812 | 71705.15 |
| RBM14 | Q96PK6-5 | 56369.344 | 57611.234 |
| RBM15 | Q96T37-2 | 0 | 0 |
| RBM15B | Q8NDT2 | 0 | 0 |
| RBM17 | Q96I25 | 37985.95 | 0 |
| RBM19 | Q9Y4C8 | 0 | 0 |
| RBM22 | Q9NW64 | 276440.19 | 136545.31 |
| RBM22 | Q9NW64-2 | 0 | 0 |
| RBM25 | P49756 | 0 | 0 |
| RBM25 | P49756-2 | 0 | 0 |
| RBM26 | Q5T8P6 | 0 | 0 |
| RBM26 | Q5T8P6-2 | 0 | 0 |
| RBM26 | Q5T8P6-3 | 0 | 0 |
| RBM27 | Q9P2N5 | 0 | 0 |
| RBM28 | Q9NW13-2 | 0 | 0 |
| RBM28 | Q9NW13 | 0 | 0 |
| RBM3 | P98179 | 284187.88 | 1440395.6 |
| RBM33 | Q96EV2 | 0 | 0 |
| RBM34 | P42696 | 0 | 0 |
| RBM39 | Q14498-2 | 171862.166 | 58340.973 |
| RBM4 | Q9BWF3 | 67253.38 | 61441.86 |
| RBM42 | Q9BTD8-2 | 66663.44 | 70635.4 |
| RBM45 | Q8IUH3-3 | 0 | 0 |
| RBM4B | Q9BQ04 | 0 | 0 |
| RBM5 | P52756 | 0 | 0 |
| RBM6 | P78332 | 0 | 0 |
| RBM7 | Q9Y580 | 0 | 0 |
| RBM8A | Q9Y5S9-2 | 601066.56 | 58084.617 |
| RBMS1 | P29558-2 | 0 | 0 |
| RBMS2 | Q15434 | 0 | 0 |
| RBMS3 | Q6XE24-3 | 0 | 0 |
| RBMX | P38159 | 0 | 49046.96 |
| RBMX2 | Q9Y388 | 0 | 0 |
| RBP1 | P09455 | 437575.8 | 0 |
| RBP1 | P09455-2 | 0 | 0 |
| RBP4 | P02753 | 596080.8 | 0 |
| RBPJ | Q06330-2 | 0 | 0 |
| RBPJ | Q06330 | 0 | 0 |

| Gene | ID | s4_44 | s4_45 |
|---|---|---|---|
| RBPMS | Q93062-3 | 0 | 0 |
| RBSN | Q9H1K0 | 0 | 0 |
| RBX1 | P62877 | 0 | 0 |
| RCC1 | P18754-2 | 144898.36 | 0 |
| RCC2 | Q9P258 | 156818.78 | 0 |
| RCL1 | Q9Y2P8 | 0 | 0 |
| RCN1 | Q15293 | 326884.16 | 1144396.4 |
| RCN1 | Q15293-2 | 0 | 0 |
| RCN2 | Q14257-2 | 874097.49 | 710333.28 |
| RCN3 | Q96D15 | 378867.6 | 1861423.4 |
| RCOR1 | Q9UKL0 | 38318.945 | 49196.188 |
| RCOR2 | Q8IZ40 | 0 | 0 |
| RCOR3 | Q9P2K3-2 | 31153.986 | 42808.51 |
| RCSD1 | Q6JBY9 | 0 | 0 |
| RDH11 | Q8TC12-2 | 0 | 0 |
| RDH13 | Q8NBN7 | 0 | 0 |
| RDH13 | Q8NBN7-2 | 0 | 0 |
| RDH14 | Q9HBH5 | 0 | 0 |
| RDX | P35241-5 | 474957.71 | 602342.56 |
| REC8 | O95072-2 | 0 | 0 |
| RECK | O95980 | 0 | 0 |
| RECQL | P46063 | 129878.82 | 0 |
| REEP5 | Q00765 | 0 | 0 |
| RELA | Q04206-2 | 0 | 0 |
| RELCH | Q9P260-2 | 0 | 0 |
| RELL1 | Q8IUW5 | 0 | 0 |
| REPIN1 | Q9BWE0-4 | 0 | 0 |
| REPS1 | Q96D71-2 | 0 | 26451.809 |
| REPS2 | Q8NFH8-3 | 0 | 0 |
| RER1 | O15258 | 0 | 0 |
| RERE | Q9P2R6 | 0 | 0 |
| RETN | Q9HD89 | 0 | 0 |
| RETREG3 | Q86VR2 | 0 | 0 |
| REV1 | Q9UBZ9-2 | 0 | 0 |
| REXO2 | Q9Y3B8-2 | 0 | 0 |
| RFC1 | P35251-2 | 0 | 0 |
| RFC2 | P35250 | 0 | 0 |
| RFC3 | P40938 | 0 | 0 |
| RFC3 | P40938-2 | 0 | 0 |
| RFC4 | P35249 | 0 | 0 |
| RFC5 | P40937-2 | 0 | 0 |
| RFLNA | Q6ZTI6-2 | 0 | 0 |
| RFLNA | Q6ZTI6 | 0 | 0 |

| Gene | ID | s4_44 | s4_45 |
| --- | --- | --- | --- |
| RFTN1 | Q14699 | 0 | 0 |
| RFTN2 | Q52LD8 | 0 | 0 |
| RFX1 | P22670 | 0 | 0 |
| RFX2 | P48378-2 | 0 | 0 |
| RFX3 | P48380-2 | 0 | 0 |
| RGN | Q15493 | 0 | 0 |
| RGS10 | O43665-1 | 0 | 0 |
| RHAG | Q02094 | 0 | 0 |
| RHBDD2 | Q6NTF9-2 | 0 | 0 |
| RHBDD3 | Q9Y3P4 | 0 | 0 |
| RHCE | P18577-10 | 0 | 0 |
| RHEB | Q15382 | 0 | 0 |
| RHOA | P61586 | 390508.62 | 0 |
| RHOB | P62745 | 643078.9 | 0 |
| RHOC | P08134 | 515972.12 | 0 |
| RHOG | P84095 | 0 | 0 |
| RHOJ | Q9H4E5-2 | 0 | 0 |
| RHOT1 | Q8IXI2-2 | 0 | 0 |
| RHOT2 | Q8IXI1 | 35183.395 | 32839.305 |
| RHOT2 | Q8IXI1-2 | 0 | 0 |
| RIC8A | Q9NPQ8-3 | 139626.52 | 0 |
| RIC8A | Q9NPQ8-4 | 139652.97 | 0 |
| RICTOR | Q6R327-3 | 0 | 0 |
| RIDA | P52758 | 0 | 0 |
| RIF1 | Q5UIP0-2 | 0 | 0 |
| RILP | Q96NA2 | 0 | 0 |
| RILPL1 | Q5EBL4-2 | 0 | 0 |
| RIMS2 | Q9UQ26-1 | 0 | 0 |
| RING1 | Q06587-2 | 0 | 0 |
| RING1 | Q06587 | 0 | 0 |
| RINT1 | Q6NUQ1 | 0 | 0 |
| RIOK1 | Q9BRS2 | 0 | 0 |
| RIOK2 | Q9BVS4-2 | 0 | 0 |
| RIOX1 | Q9H6W3 | 0 | 0 |
| RIOX2 | Q8IUF8-2 | 0 | 0 |
| RIPK1 | Q13546 | 0 | 0 |
| RIPK1 | Q13546-2 | 0 | 0 |
| RIPOR1 | Q6ZS17-2 | 0 | 0 |
| RMDN1 | Q96DB5 | 146198.98 | 0 |
| RMDN3 | Q96TC7-2 | 0 | 49407.76 |
| RNASE1 | P07998 | 0 | 0 |
| RNASE3 | P12724 | 0 | 0 |
| RNASEH2A | O75792 | 0 | 0 |

| Gene | ID | s4_44 | s4_45 |
|---|---|---|---|
| RNASEH2C | Q8TDP1 | 0 | 0 |
| RNF114 | Q9Y508-2 | 0 | 0 |
| RNF121 | Q9H920 | 0 | 0 |
| RNF123 | Q5XPI4-2 | 0 | 0 |
| RNF2 | Q99496 | 0 | 0 |
| RNF20 | Q5VTR2 | 0 | 0 |
| RNF213 | Q63HN8-4 | 0 | 0 |
| RNF214 | Q8ND24 | 0 | 0 |
| RNF220 | Q5VTB9-3 | 0 | 0 |
| RNF227 | A6NIN4 | 0 | 0 |
| RNF25 | Q96BH1 | 0 | 0 |
| RNF39 | Q9H2S5 | 0 | 0 |
| RNF40 | O75150-3 | 0 | 0 |
| RNF40 | O75150 | 0 | 0 |
| RNF41 | Q9H4P4-2 | 0 | 0 |
| RNF5 | Q99942 | 0 | 0 |
| RNF7 | Q9UBF6 | 0 | 0 |
| RNF7 | Q9UBF6-4 | 0 | 0 |
| RNGTT | O60942-2 | 0 | 0 |
| RNH1 | P13489 | 733632.736 | 772468.342 |
| RNMT | O43148-2 | 0 | 0 |
| RNPEP | Q9H4A4 | 0 | 0 |
| RNPS1 | Q15287-2 | 82250.086 | 0 |
| RO60 | P10155 | 207158.9 | 0 |
| RO60 | P10155-3 | 0 | 0 |
| ROBO1 | Q9Y6N7-2 | 0 | 0 |
| ROBO2 | Q9HCK4-2 | 0 | 0 |
| ROCK1 | Q13464 | 0 | 0 |
| ROCK2 | O75116 | 180135.38 | 0 |
| ROMO1 | P60602-2 | 0 | 0 |
| ROR1 | Q01973 | 0 | 0 |
| RP2 | O75695 | 0 | 0 |
| RPA1 | P27694 | 265319.03 | 0 |
| RPA2 | P15927-2 | 201722.56 | 0 |
| RPA3 | P35244 | 190293.23 | 0 |
| RPAP3 | Q9H6T3-2 | 55257.418 | 0 |
| RPE | Q96AT9 | 250547.06 | 0 |
| RPE | Q96AT9-2 | 0 | 0 |
| RPF1 | Q9H9Y2 | 0 | 0 |
| RPF2 | Q9H7B2 | 88713.58 | 0 |
| RPGR | Q92834-2 | 0 | 0 |
| RPIA | P49247 | 0 | 0 |
| RPL10 | P27635 | 694160.39 | 187576.88 |

| Gene | ID | s4_44 | s4_45 |
| --- | --- | --- | --- |
| RPL10A | P62906 | 123927.53 | 290662.8 |
| RPL11 | P62913 | 653628.44 | 0 |
| RPL12 | P30050 | 497217.78 | 2344948.8 |
| RPL13 | P26373 | 14328.173 | 18157.543 |
| RPL13A | P40429 | 1081343.09 | 248512.78 |
| RPL14 | P50914 | 646262.4 | 238375.6 |
| RPL15 | P61313 | 453181.416 | 241234.39 |
| RPL17 | P18621-3 | 1928051.76 | 1499297.69 |
| RPL18 | Q07020-2 | 120524.05 | 158360.78 |
| RPL18A | Q02543 | 73282.375 | 70823.92 |
| RPL19 | P84098 | 0 | 0 |
| RPL21 | P46778 | 436357.99 | 777696.146 |
| RPL22 | P35268 | 842574.25 | 541900.7 |
| RPL23 | P62829 | 1037921.77 | 1987994.43 |
| RPL23A | P62750 | 515918.2 | 310273.66 |
| RPL24 | P83731 | 0 | 0 |
| RPL26 | P61254 | 0 | 0 |
| RPL27 | P61353 | 0 | 556448.5 |
| RPL27A | P46776 | 0 | 0 |
| RPL28 | P46779-2 | 83659.22 | 81836.5 |
| RPL29 | P47914 | 0 | 0 |
| RPL3 | P39023 | 1649786.89 | 1385263.34 |
| RPL30 | P62888 | 0 | 0 |
| RPL31 | P62899 | 0 | 785412.56 |
| RPL31 | P62899-2 | 0 | 0 |
| RPL32 | P62910 | 0 | 0 |
| RPL34 | P49207 | 0 | 0 |
| RPL35 | P42766 | 0 | 632607.06 |
| RPL35A | P18077 | 0 | 0 |
| RPL36 | Q9Y3U8 | 0 | 0 |
| RPL36A | P83881 | 0 | 0 |
| RPL37A | P61513 | 0 | 0 |
| RPL38 | P63173 | 132470.34 | 0 |
| RPL39P5 | Q59GN2 | 0 | 0 |
| RPL3L | Q92901 | 236577.29 | 55969.438 |
| RPL4 | P36578 | 1130057.06 | 1492927.305 |
| RPL5 | P46777 | 836160.86 | 587421.716 |
| RPL6 | Q02878 | 956847.76 | 654778.57 |
| RPL7 | P18124 | 381676.395 | 95557.445 |
| RPL7A | P62424 | 128239.49 | 178004.38 |
| RPL7L1 | Q6DKI1 | 0 | 0 |
| RPL8 | P62917 | 670981.1 | 243454.4 |
| RPL9 | P32969 | 1677876.06 | 843189.17 |

| Gene | ID | s4_44 | s4_45 |
| --- | --- | ---: | ---: |
| RPLP0 | P05388 | 3721359.46 | 2355632.99 |
| RPLP1 | P05386 | 1072696.1 | 1015656.2 |
| RPLP2 | P05387 | 595086.1 | 1224510.4 |
| RPN1 | P04843 | 752959.9 | 725540.38 |
| RPN2 | P04844 | 584127.4 | 698897.104 |
| RPP30 | P78346-2 | 0 | 0 |
| RPRD1A | Q96P16 | 0 | 0 |
| RPRD1B | Q9NQG5 | 191359.23 | 0 |
| RPRD2 | Q5VT52-2 | 0 | 0 |
| RPRD2 | Q5VT52-3 | 0 | 0 |
| RPS10 | P46783 | 314614.94 | 1124198.8 |
| RPS11 | P62280 | 570936.91 | 194738.02 |
| RPS12 | P25398 | 647734.2 | 1090059.4 |
| RPS13 | P62277 | 1181873.69 | 632332.13 |
| RPS14 | P62263 | 59406.996 | 989612.3 |
| RPS15 | P62841 | 703263.6 | 79119.2 |
| RPS15A | P62244 | 619715.4 | 1036540.06 |
| RPS16 | P62249 | 0 | 0 |
| RPS17 | P08708 | 1557729.9 | 501267.11 |
| RPS18 | P62269 | 0 | 0 |
| RPS19 | P39019 | 0 | 0 |
| RPS2 | P15880 | 859729.2 | 1197896.44 |
| RPS20 | P60866 | 0 | 0 |
| RPS20 | P60866-2 | 0 | 0 |
| RPS21 | P63220 | 193158.92 | 0 |
| RPS23 | P62266 | 346478.47 | 463327.38 |
| RPS24 | P62847-2 | 428384.87 | 1046949.885 |
| RPS25 | P62851 | 0 | 0 |
| RPS26 | P62854 | 0 | 0 |
| RPS27 | P42677 | 0 | 0 |
| RPS27A | P62979 | 4605951.06 | 276442.9 |
| RPS27L | Q71UM5 | 0 | 0 |
| RPS28 | P62857 | 0 | 0 |
| RPS29 | P62273 | 0 | 0 |
| RPS3 | P23396 | 1524579.26 | 1617192.26 |
| RPS3A | P61247 | 1597205.66 | 1545085.31 |
| RPS4X | P62701 | 794804.23 | 669634.88 |
| RPS4Y1 | P22090 | 0 | 0 |
| RPS5 | P46782 | 559134.75 | 1244410.02 |
| RPS6 | P62753 | 575870.21 | 90903.984 |
| RPS6KA1 | Q15418-2 | 0 | 0 |
| RPS6KA3 | P51812 | 0 | 0 |
| RPS6KB1 | P23443-2 | 0 | 0 |

| Gene | ID | s4_44 | s4_45 |
| --- | --- | --- | --- |
| RPS7 | P62081 | 2579857.624 | 1310398.5 |
| RPS8 | P62241 | 465950.08 | 868327.65 |
| RPS9 | P46781 | 0 | 0 |
| RPSA | P08865 | 1529492.07 | 1800488.99 |
| RPTOR | Q8N122-3 | 0 | 0 |
| RPUSD2 | Q8IZ73 | 0 | 0 |
| RRAGA | Q7L523 | 0 | 0 |
| RRAGC | Q9HB90 | 0 | 0 |
| RRAGD | Q9NQL2 | 0 | 0 |
| RRAS | P10301 | 102497.41 | 0 |
| RRAS2 | P62070-3 | 0 | 0 |
| RRBP1 | Q9P2E9 | 216608.845 | 465270.28 |
| RRM1 | P23921 | 0 | 0 |
| RRM2 | P31350-2 | 0 | 0 |
| RRM2B | Q7LG56-6 | 0 | 0 |
| RRP12 | Q5JTH9-2 | 0 | 0 |
| RRP15 | Q9Y3B9 | 0 | 0 |
| RRP1B | Q14684-2 | 0 | 0 |
| RRP7A | Q9Y3A4 | 0 | 0 |
| RRP9 | O43818 | 0 | 0 |
| RRS1 | Q15050 | 0 | 0 |
| RSBN1 | Q5VWQ0 | 0 | 0 |
| RSBN1L | Q6PCB5 | 0 | 0 |
| RSC1A1 | Q92681 | 0 | 0 |
| RSF1 | Q96T23-2 | 0 | 0 |
| RSL1D1 | O76021 | 0 | 0 |
| RSL24D1 | Q9UHA3 | 0 | 0 |
| RSRC2 | Q7L4I2-2 | 0 | 0 |
| RSU1 | Q15404 | 360035.25 | 0 |
| RSU1 | Q15404-2 | 0 | 0 |
| RTCA | O00442-2 | 63768.754 | 0 |
| RTCB | Q9Y3I0 | 342378.44 | 283277.9 |
| RTF1 | Q92541 | 0 | 0 |
| RTF2 | Q9BY42 | 0 | 0 |
| RTKN | Q9BST9-2 | 0 | 0 |
| RTKN | Q9BST9 | 0 | 0 |
| RTL1 | A6NKG5 | 0 | 0 |
| RTN1 | Q16799 | 0 | 0 |
| RTN1 | Q16799-3 | 0 | 0 |
| RTN1 | Q16799-2 | 0 | 0 |
| RTN2 | O75298 | 412198.88 | 398500 |
| RTN2 | O75298-3 | 90096.29 | 91848.5 |
| RTN3 | O95197-2 | 0 | 0 |

| Gene | ID | s4_44 | s4_45 |
| --- | --- | --- | --- |
| RTN3 | O95197-3 | 0 | 0 |
| RTN4 | Q9NQC3 | 2135512.536 | 1922617.7 |
| RTN4 | Q9NQC3-2 | 2101304.76 | 1869133.48 |
| RTN4 | Q9NQC3-3 | 348004.72 | 330206.2 |
| RTN4IP1 | Q8WWV3-2 | 0 | 0 |
| RTRAF | Q9Y224 | 327658.16 | 356449.3 |
| RUFY1 | Q96T51 | 0 | 0 |
| RUNX1T1 | Q06455-2 | 0 | 0 |
| RUSF1 | Q96GQ5 | 0 | 0 |
| RUVBL1 | Q9Y265 | 430015.644 | 737723.68 |
| RUVBL2 | Q9Y230 | 308477.664 | 457284.383 |
| RUVBL2 | Q9Y230-2 | 0 | 0 |
| RXRA | P19793-2 | 0 | 0 |
| RXRB | P28702-3 | 0 | 0 |
| RYR1 | P21817-2 | 285995.87 | 54788.734 |
| RYR3 | Q15413-2 | 79104.03 | 56333.41 |
| S100A1 | P23297 | 0 | 0 |
| S100A10 | P60903 | 100702.58 | 828334.4 |
| S100A11 | P31949 | 1189331.5 | 1111912.1 |
| S100A12 | P80511 | 0 | 0 |
| S100A13 | Q99584 | 0 | 0 |
| S100A16 | Q96FQ6 | 0 | 0 |
| S100A3 | P33764 | 0 | 0 |
| S100A4 | P26447 | 0 | 0 |
| S100A6 | P06703 | 0 | 0 |
| S100A7 | P31151 | 0 | 0 |
| S100A7L2 | Q5SY68 | 0 | 0 |
| S100A8 | P05109 | 0 | 0 |
| S100A9 | P06702 | 0 | 0 |
| S100B | P04271 | 277815.6 | 0 |
| S100P | P25815 | 0 | 0 |
| SAA1 | P0DJI8 | 0 | 0 |
| SAAL1 | Q96ER3 | 0 | 0 |
| SACM1L | Q9NTJ5 | 163385.73 | 0 |
| SACS | Q9NZJ4-2 | 0 | 0 |
| SACS | Q9NZJ4 | 62209.617 | 43072.504 |
| SAE1 | Q9UBE0 | 255737.25 | 0 |
| SAE1 | Q9UBE0-2 | 0 | 0 |
| SAFB | Q15424-3 | 233238.69 | 99114.71 |
| SAFB2 | Q14151 | 210032.88 | 92269.8 |
| SALL1 | Q9NSC2-2 | 0 | 0 |
| SAMD1 | Q6SPF0 | 0 | 0 |
| SAMD4A | Q9UPU9-2 | 0 | 0 |

| Gene | ID | s4_44 | s4_45 |
| --- | --- | --- | --- |
| SAMD4B | Q5PRF9 | 0 | 0 |
| SAMHD1 | Q9Y3Z3 | 113514.01 | 0 |
| SAMM50 | Q9Y512 | 107505.966 | 108983.252 |
| SAP130 | Q9H0E3-2 | 0 | 0 |
| SAP130 | Q9H0E3-3 | 0 | 0 |
| SAP18 | O00422-2 | 316225.38 | 0 |
| SAP30 | O75446 | 0 | 0 |
| SAP30BP | Q9UHR5-2 | 0 | 0 |
| SAR1A | Q9NR31 | 340325.56 | 280943.72 |
| SAR1A | Q9NR31-2 | 0 | 0 |
| SAR1B | Q9Y6B6 | 0 | 0 |
| SARDH | Q9UL12 | 0 | 0 |
| SARDH | Q9UL12-2 | 0 | 0 |
| SARNP | P82979 | 80014.27 | 0 |
| SARS1 | P49591 | 179642.38 | 0 |
| SARS2 | Q9NP81 | 0 | 0 |
| SART1 | O43290 | 0 | 0 |
| SART3 | Q15020-4 | 0 | 0 |
| SASH1 | O94885 | 0 | 0 |
| SASH3 | O75995 | 0 | 0 |
| SAT2 | Q96F10 | 0 | 0 |
| SBDS | Q9Y3A5 | 513258.5 | 481581.28 |
| SBF1 | O95248-4 | 0 | 0 |
| SBNO1 | A3KN83-2 | 0 | 0 |
| SBSN | Q6UWP8 | 0 | 0 |
| SBSPON | Q8IVN8 | 0 | 0 |
| SCAF1 | Q9H7N4 | 0 | 0 |
| SCAF4 | O95104-2 | 0 | 45621.31 |
| SCAF8 | Q9UPN6-2 | 0 | 43445.945 |
| SCAI | Q8N9R8-2 | 0 | 0 |
| SCAMP1 | O15126 | 0 | 0 |
| SCAMP2 | O15127 | 0 | 0 |
| SCAMP3 | O14828 | 0 | 0 |
| SCAMP4 | Q969E2-2 | 0 | 0 |
| SCARA3 | Q6AZY7 | 0 | 0 |
| SCARA5 | Q6ZMJ2-2 | 0 | 0 |
| SCARB2 | Q14108 | 168761.8 | 0 |
| SCCPDH | Q8NBX0 | 247327.98 | 0 |
| SCD5 | Q86SK9-2 | 0 | 0 |
| SCEL | O95171-2 | 0 | 0 |
| SCFD1 | Q8WVM8 | 276670.39 | 74559.19 |
| SCFD2 | Q8WU76-2 | 0 | 0 |
| SCGB2A1 | O75556 | 0 | 0 |

| Gene | ID | s4_44 | s4_45 |
| --- | --- | --- | --- |
| SCIN | Q9Y6U3 | 0 | 0 |
| SCIN | Q9Y6U3-3 | 0 | 0 |
| SCLY | Q96I15 | 0 | 0 |
| SCML2 | Q9UQR0 | 0 | 0 |
| SCN1B | Q07699 | 0 | 0 |
| SCN7A | Q01118 | 0 | 0 |
| SCOC | Q9UIL1-2 | 0 | 0 |
| SCP2 | P22307-8 | 0 | 0 |
| SCP2 | P22307 | 0 | 0 |
| SCPEP1 | Q9HB40 | 0 | 0 |
| SCPEP1 | Q9HB40-2 | 0 | 0 |
| SCRIB | Q14160-3 | 0 | 0 |
| SCRN1 | Q12765-2 | 236379.84 | 362699.8 |
| SCRN2 | Q96FV2-2 | 0 | 0 |
| SCRN3 | Q0VDG4-2 | 0 | 0 |
| SCUBE3 | Q8IX30-2 | 0 | 0 |
| SCYL1 | Q96KG9-2 | 0 | 0 |
| SCYL1 | Q96KG9-6 | 0 | 0 |
| SCYL2 | Q6P3W7 | 0 | 0 |
| SDC1 | P18827 | 0 | 0 |
| SDC2 | P34741 | 0 | 0 |
| SDCBP | O00560-2 | 345824.615 | 586987.3 |
| SDCBP2 | Q9H190 | 0 | 0 |
| SDF2 | Q99470 | 0 | 0 |
| SDF2L1 | Q9HCN8 | 0 | 0 |
| SDF4 | Q9BRK5 | 0 | 0 |
| SDHA | P31040 | 411513.8 | 710992.01 |
| SDHA | P31040-2 | 0 | 0 |
| SDHB | P21912 | 267965.56 | 57660.6 |
| SDHC | Q99643-3 | 0 | 0 |
| SDK2 | Q58EX2-2 | 0 | 0 |
| SDK2 | Q58EX2-3 | 0 | 0 |
| SDR16C5 | Q8N3Y7 | 0 | 0 |
| SDR39U1 | Q9NRG7 | 0 | 0 |
| SEC11A | P67812-3 | 39459.973 | 0 |
| SEC13 | P55735-3 | 661135.125 | 839628.92 |
| SEC14L3 | Q9UDX4 | 0 | 0 |
| SEC16A | O15027-2 | 58967.527 | 66655.43 |
| SEC22A | Q96IW7 | 0 | 0 |
| SEC22B | O75396 | 159863.315 | 76607.96 |
| SEC23A | Q15436 | 252349.14 | 157494.28 |
| SEC23IP | Q9Y6Y8 | 0 | 0 |
| SEC23IP | Q9Y6Y8-2 | 0 | 34733.617 |

| Gene | ID | s4_44 | s4_45 |
| --- | --- | --- | --- |
| SEC24A | O95486 | 0 | 0 |
| SEC24B | O95487-2 | 55414.66 | 59890.348 |
| SEC24C | P53992 | 44123.797 | 79973.43 |
| SEC24D | O94855-2 | 0 | 0 |
| SEC31A | O94979-2 | 330236.69 | 570654.55 |
| SEC31A | O94979-10 | 0 | 0 |
| SEC61A1 | P61619 | 0 | 58345.312 |
| SEC61B | P60468 | 0 | 0 |
| SEC61G | P60059 | 0 | 0 |
| SEC62 | Q99442 | 0 | 0 |
| SEC63 | Q9UGP8 | 0 | 0 |
| SEH1L | Q96EE3-1 | 69464.63 | 126344.16 |
| SEL1L | Q9UBV2 | 161762.428 | 77241.57 |
| SELENBP1 | Q13228 | 418565.38 | 701656.56 |
| SELENBP1 | Q13228-4 | 0 | 0 |
| SELENBP1 | Q13228-2 | 0 | 0 |
| SELENOF | O60613 | 0 | 0 |
| SELENOH | Q8IZQ5 | 0 | 0 |
| SELENOI | Q9C0D9 | 0 | 0 |
| SELENOW | P63302 | 426257.97 | 0 |
| SELP | P16109 | 0 | 0 |
| SEMA3C | Q99985 | 0 | 0 |
| SEMA6D | Q8NFY4-3 | 0 | 0 |
| SEMG1 | P04279-2 | 0 | 0 |
| SEMG2 | Q02383 | 0 | 0 |
| SENP1 | Q9P0U3-2 | 0 | 0 |
| SENP3 | Q9H4L4 | 0 | 0 |
| SENP8 | Q96LD8 | 0 | 0 |
| SEPHS1 | P49903 | 140143.1 | 0 |
| SEPHS1 | P49903-3 | 0 | 0 |
| SEPTIN10 | Q9P0V9-2 | 158635.77 | 0 |
| SEPTIN11 | Q9NVA2 | 1546922.48 | 697286.78 |
| SEPTIN2 | Q15019-2 | 674711.815 | 1528150.466 |
| SEPTIN3 | Q9UH03-2 | 0 | 0 |
| SEPTIN4 | O43236-2 | 121457.95 | 0 |
| SEPTIN5 | Q99719 | 106019.695 | 0 |
| SEPTIN5 | Q99719-2 | 0 | 0 |
| SEPTIN6 | Q14141-2 | 204721.02 | 633969 |
| SEPTIN7 | Q16181-2 | 1655242.25 | 1328706.06 |
| SEPTIN8 | Q92599-2 | 411006.7 | 0 |
| SEPTIN9 | Q9UHD8-5 | 713072.86 | 740515.826 |
| SERBP1 | Q8NC51 | 0 | 0 |
| SERBP1 | Q8NC51-3 | 1679108.6 | 0 |

| Gene | ID | s4_44 | s4_45 |
| --- | --- | --- | --- |
| SERINC1 | Q9NRX5 | 0 | 0 |
| SERPINA1 | P01009 | 2310050.773 | 4155742.48 |
| SERPINA10 | Q9UK55 | 0 | 0 |
| SERPINA3 | P01011 | 137134.83 | 436568.1 |
| SERPINA4 | P29622 | 0 | 0 |
| SERPINA5 | P05154 | 0 | 0 |
| SERPINA6 | P08185 | 0 | 0 |
| SERPINA7 | P05543 | 0 | 0 |
| SERPINB1 | P30740 | 0 | 0 |
| SERPINB10 | P48595 | 0 | 0 |
| SERPINB12 | Q96P63-2 | 0 | 0 |
| SERPINB13 | Q9UIV8 | 0 | 0 |
| SERPINB14 | P01012 | 0 | 0 |
| SERPINB2 | P05120 | 0 | 0 |
| SERPINB3 | P29508 | 0 | 0 |
| SERPINB3 | P29508-2 | 0 | 0 |
| SERPINB4 | P48594 | 0 | 0 |
| SERPINB5 | P36952 | 0 | 0 |
| SERPINB6 | P35237 | 264615.284 | 572262.06 |
| SERPINB7 | O75635-2 | 0 | 0 |
| SERPINB9 | P50453 | 0 | 0 |
| SERPINC1 | P01008 | 157244.44 | 289317.44 |
| SERPIND1 | P05546 | 0 | 0 |
| SERPINE1 | P05121-2 | 0 | 0 |
| SERPINE2 | P07093-2 | 0 | 0 |
| SERPINF1 | P36955 | 216689.12 | 644372.44 |
| SERPINF2 | P08697 | 165871.11 | 0 |
| SERPINF2 | P08697-2 | 0 | 0 |
| SERPING1 | P05155-2 | 0 | 0 |
| SERPINH1 | P50454 | 2390918.53 | 5636884.635 |
| SERPINI1 | Q99574 | 0 | 0 |
| SESN1 | Q9Y6P5-2 | 0 | 0 |
| SESN3 | P58005-3 | 0 | 0 |
| SESTD1 | Q86VW0 | 0 | 0 |
| SET | Q01105 | 1393479.1 | 1746710.4 |
| SET | Q01105-2 | 1484530.2 | 1991977.2 |
| SETD1A | O15047 | 0 | 0 |
| SETD2 | Q9BYW2-2 | 0 | 0 |
| SETD3 | Q86TU7 | 0 | 0 |
| SETD7 | Q8WTS6 | 491743.94 | 0 |
| SETD9 | Q8NE22-2 | 0 | 0 |
| SETDB1 | Q15047-3 | 0 | 0 |
| SF1 | Q15637-2 | 272729.62 | 0 |

| Gene | ID | s4_44 | s4_45 |
|---|---|---|---|
| SF1 | Q15637-5 | 120859.375 | 143109.31 |
| SF1 | Q15637-6 | 120859.375 | 143109.31 |
| SF3A1 | Q15459 | 341208.94 | 374492.91 |
| SF3A2 | Q15428 | 97846.24 | 0 |
| SF3A3 | Q12874 | 144748.47 | 0 |
| SF3B1 | O75533 | 177986.92 | 0 |
| SF3B2 | Q13435 | 273902.133 | 50499.11 |
| SF3B3 | Q15393 | 257773.93 | 0 |
| SF3B4 | Q15427 | 212485.48 | 69524.9 |
| SF3B5 | Q9BWJ5 | 0 | 0 |
| SF3B6 | Q9Y3B4 | 0 | 0 |
| SFN | P31947 | 773793.94 | 0 |
| SFN | P31947-2 | 0 | 0 |
| SFPQ | P23246 | 508462.31 | 1512836.79 |
| SFRP1 | Q8N474 | 0 | 0 |
| SFSWAP | Q12872-2 | 0 | 0 |
| SFT2D3 | Q587I9 | 0 | 0 |
| SFXN1 | Q9H9B4 | 61214.914 | 70366.75 |
| SFXN3 | Q9BWM7 | 61584.25 | 70873.555 |
| SGCA | Q16586 | 0 | 0 |
| SGCA | Q16586-2 | 0 | 0 |
| SGCB | Q16585 | 216799.4 | 81203.86 |
| SGCD | Q92629-2 | 301904.62 | 45542.69 |
| SGCE | O43556-3 | 0 | 0 |
| SGCG | Q13326 | 192816.384 | 42511.1 |
| SGPL1 | O95470 | 0 | 0 |
| SGSH | P51688 | 0 | 0 |
| SGTA | O43765 | 194275.34 | 0 |
| SGTB | Q96EQ0 | 0 | 0 |
| SH2D4A | Q9H788-2 | 0 | 0 |
| SH3BGR | P55822 | 400168.88 | 389742.97 |
| SH3BGRL | O75368 | 356415.88 | 448410.2 |
| SH3BGRL2 | Q9UJC5 | 0 | 0 |
| SH3BGRL3 | Q9H299 | 212322.64 | 0 |
| SH3BP1 | Q9Y3L3-2 | 0 | 0 |
| SH3BP5L | Q7L8J4 | 0 | 0 |
| SH3GL1 | Q99961 | 111338.84 | 0 |
| SH3GLB1 | Q9Y371-2 | 560633.3 | 54225.105 |
| SH3GLB1 | Q9Y371-3 | 0 | 0 |
| SH3GLB2 | Q9NR46-2 | 215127.735 | 29675.041 |
| SH3KBP1 | Q96B97-2 | 116705.44 | 0 |
| SH3PXD2A | Q5TCZ1-3 | 0 | 0 |
| SH3PXD2B | A1X283 | 0 | 0 |

| Gene | ID | s4_44 | s4_45 |
| --- | --- | --- | --- |
| SHANK2 | Q9UPX8-3 | 0 | 0 |
| SHC1 | P29353-2 | 0 | 0 |
| SHC1 | P29353-6 | 0 | 0 |
| SHISA4 | Q96DD7 | 0 | 0 |
| SHMT1 | P34896-2 | 0 | 0 |
| SHMT2 | P34897-3 | 110859.51 | 0 |
| SHMT2 | P34897-2 | 0 | 0 |
| SHOC2 | Q9UQ13 | 0 | 0 |
| SHOX | O15266-2 | 0 | 0 |
| SHOX2 | O60902-2 | 0 | 0 |
| SHPK | Q9UHJ6 | 0 | 0 |
| SHROOM3 | Q8TF72 | 0 | 0 |
| SIGMAR1 | Q99720 | 0 | 0 |
| SIK2 | Q9H0K1 | 0 | 0 |
| SIK3 | Q9Y2K2-7 | 0 | 0 |
| SIN3A | Q96ST3 | 0 | 0 |
| SIPA1 | Q96FS4 | 0 | 0 |
| SIPA1L2 | Q9P2F8 | 0 | 0 |
| SIRPA | P78324-4 | 0 | 0 |
| SIRT1 | Q96EB6-2 | 0 | 0 |
| SIRT2 | Q8IXJ6-2 | 186435 | 0 |
| SIRT3 | Q9NTG7 | 0 | 0 |
| SIRT5 | Q9NXA8-2 | 0 | 0 |
| SIX1 | Q15475 | 0 | 0 |
| SIX4 | Q9UIU6 | 0 | 0 |
| SKI | P12755 | 0 | 0 |
| SKIV2L | Q15477 | 0 | 0 |
| SKP1 | P63208 | 293063.13 | 39751.27 |
| SKP1 | P63208-2 | 0 | 0 |
| SLAIN2 | Q9P270 | 0 | 0 |
| SLC12A2 | P55011-3 | 0 | 0 |
| SLC12A7 | Q9Y666 | 0 | 0 |
| SLC12A9 | Q9BXP2 | 0 | 0 |
| SLC16A1 | P53985 | 0 | 0 |
| SLC16A3 | O15427 | 0 | 0 |
| SLC1A4 | P43007-2 | 0 | 0 |
| SLC1A5 | Q15758-2 | 0 | 0 |
| SLC22A3 | O75751 | 0 | 0 |
| SLC25A1 | P53007 | 0 | 0 |
| SLC25A10 | Q9UBX3-2 | 0 | 0 |
| SLC25A11 | Q02978 | 185307.277 | 159573.251 |
| SLC25A12 | O75746 | 110873.203 | 114504.13 |
| SLC25A13 | Q9UJS0-2 | 59064.406 | 56443.977 |

| Gene | ID | s4_44 | s4_45 |
| --- | --- | ---: | ---: |
| SLC25A20 | O43772 | 0 | 0 |
| SLC25A22 | Q9H936 | 21389.633 | 0 |
| SLC25A24 | Q6NUK1 | 103381.086 | 116488.38 |
| SLC25A25 | Q6KCM7-2 | 0 | 0 |
| SLC25A3 | Q00325-2 | 69123.45 | 86831.88 |
| SLC25A3 | Q00325 | 68681.03 | 87613.266 |
| SLC25A4 | P12235 | 947418.29 | 1166797.8 |
| SLC25A42 | Q86VD7 | 0 | 0 |
| SLC25A46 | Q96AG3 | 0 | 0 |
| SLC25A5 | P05141 | 1121676.07 | 1177002.78 |
| SLC25A6 | P12236 | 1092363.73 | 1203024.48 |
| SLC26A2 | P50443 | 0 | 0 |
| SLC27A1 | Q6PCB7 | 0 | 0 |
| SLC27A3 | Q5K4L6-2 | 0 | 0 |
| SLC27A3 | Q5K4L6 | 0 | 0 |
| SLC27A4 | Q6P1M0-2 | 0 | 0 |
| SLC27A5 | Q9Y2P5-2 | 0 | 0 |
| SLC29A4 | Q7RTT9-2 | 0 | 0 |
| SLC2A1 | P11166 | 0 | 0 |
| SLC2A4 | P14672 | 0 | 0 |
| SLC2A5 | P22732 | 0 | 0 |
| SLC30A5 | Q8TAD4-3 | 0 | 0 |
| SLC30A6 | Q6NXT4-2 | 0 | 0 |
| SLC30A7 | Q8NEW0 | 0 | 0 |
| SLC30A9 | Q6PML9 | 0 | 0 |
| SLC35B1 | P78383-2 | 0 | 0 |
| SLC35B4 | Q969S0-2 | 0 | 0 |
| SLC35E1 | Q96K37 | 0 | 0 |
| SLC37A4 | O43826-2 | 0 | 0 |
| SLC38A10 | Q9HBR0 | 0 | 0 |
| SLC38A2 | Q96QD8-2 | 0 | 0 |
| SLC39A14 | Q15043-2 | 0 | 0 |
| SLC39A6 | Q13433-2 | 0 | 0 |
| SLC39A7 | Q92504 | 0 | 0 |
| SLC3A2 | P08195-3 | 0 | 0 |
| SLC3A2 | P08195-2 | 0 | 0 |
| SLC41A3 | Q96GZ6-2 | 0 | 0 |
| SLC44A1 | Q8WWI5-2 | 0 | 0 |
| SLC44A2 | Q8IWA5-3 | 151790.72 | 0 |
| SLC44A2 | Q8IWA5-2 | 0 | 0 |
| SLC4A1 | P02730 | 400338.5 | 695779.46 |
| SLC4A1AP | Q9BWU0 | 0 | 0 |
| SLC4A3 | P48751-2 | 0 | 0 |

| Gene | ID | s4_44 | s4_45 |
|---|---|---|---|
| SLC4A7 | Q9Y6M7-12 | 0 | 0 |
| SLC66A3 | Q8N755 | 0 | 0 |
| SLC6A20 | Q9NP91-2 | 0 | 0 |
| SLC7A2 | P52569-2 | 0 | 0 |
| SLC9A3R1 | O14745 | 0 | 0 |
| SLC9A3R2 | Q15599-2 | 0 | 0 |
| SLIRP | Q9GZT3-2 | 0 | 0 |
| SLIT2 | O94813-2 | 0 | 0 |
| SLIT3 | O75094-2 | 0 | 0 |
| SLK | Q9H2G2-2 | 126353.97 | 0 |
| SLMAP | Q14BN4-2 | 167036.65 | 0 |
| SLTM | Q9NWH9 | 16026.229 | 22712.582 |
| SLU7 | O95391 | 0 | 0 |
| SMAD1 | Q15797 | 0 | 0 |
| SMAD2 | Q15796-2 | 0 | 0 |
| SMAD3 | P84022 | 0 | 0 |
| SMAD4 | Q13485 | 0 | 0 |
| SMAP | O00193 | 0 | 0 |
| SMAP1 | Q8IYB5-2 | 0 | 0 |
| SMARCA1 | P28370 | 0 | 0 |
| SMARCA1 | P28370-2 | 0 | 0 |
| SMARCA2 | P51531-2 | 0 | 0 |
| SMARCA4 | P51532-2 | 0 | 0 |
| SMARCA5 | O60264 | 0 | 0 |
| SMARCAD1 | Q9H4L7-2 | 0 | 0 |
| SMARCB1 | Q12824-2 | 0 | 0 |
| SMARCC1 | Q92922 | 282389.674 | 53607.746 |
| SMARCC2 | Q8TAQ2-2 | 145704.12 | 0 |
| SMARCC2 | Q8TAQ2 | 51182.195 | 54500.023 |
| SMARCD1 | Q96GM5-2 | 0 | 0 |
| SMARCD2 | Q92925 | 0 | 0 |
| SMARCD2 | Q92925-2 | 0 | 0 |
| SMARCD3 | Q6STE5-2 | 0 | 0 |
| SMARCD3 | Q6STE5 | 0 | 0 |
| SMARCE1 | Q969G3-2 | 0 | 0 |
| SMARCE1 | Q969G3-3 | 0 | 0 |
| SMC1A | Q14683 | 224197.5 | 53324.31 |
| SMC2 | O95347-2 | 84713.336 | 0 |
| SMC3 | Q9UQE7 | 97080.25 | 0 |
| SMC4 | Q9NTJ3 | 0 | 0 |
| SMC4 | Q9NTJ3-2 | 0 | 0 |
| SMC6 | Q96SB8-2 | 0 | 0 |
| SMCHD1 | A6NHR9 | 0 | 0 |

| Gene | ID | s4_44 | s4_45 |
| --- | --- | --- | --- |
| SMCHD1 | A6NHR9-2 | 0 | 0 |
| SMDT1 | Q9H4I9 | 0 | 0 |
| SMIM20 | Q8N5G0-2 | 0 | 0 |
| SMN1 | Q16637-2 | 0 | 0 |
| SMNDC1 | O75940 | 0 | 0 |
| SMPD4 | Q9NXE4-4 | 0 | 0 |
| SMPX | Q9UHP9 | 0 | 0 |
| SMS | P52788 | 403699.84 | 0 |
| SMS | P52788-2 | 0 | 0 |
| SMTN | P53814-5 | 442748 | 93804.6 |
| SMTN | P53814-2 | 0 | 0 |
| SMTNL1 | A8MU46 | 429370.72 | 326514.97 |
| SMTNL2 | Q2TAL5 | 90548.766 | 0 |
| SMU1 | Q2TAY7 | 188851.89 | 0 |
| SMU1 | Q2TAY7-2 | 0 | 0 |
| SMYD1 | Q8NB12 | 640918.29 | 843506.8 |
| SMYD3 | Q9H7B4-3 | 0 | 0 |
| SMYD5 | Q6GMV2 | 0 | 0 |
| SNAP23 | O00161 | 67183.45 | 0 |
| SNAP23 | O00161-2 | 0 | 0 |
| SNAP25 | P60880 | 0 | 0 |
| SNAP29 | O95721 | 0 | 0 |
| SNAP47 | Q5SQN1-4 | 0 | 0 |
| SNAPIN | O95295 | 0 | 0 |
| SNCA | P37840 | 0 | 450902.84 |
| SNCG | O76070 | 0 | 0 |
| SND1 | Q7KZF4 | 638330.94 | 869864 |
| SNF8 | Q96H20-2 | 0 | 0 |
| SNIP1 | Q8TAD8 | 0 | 0 |
| SNRNP200 | O75643 | 218421.67 | 0 |
| SNRNP27 | Q8WVK2 | 0 | 0 |
| SNRNP40 | Q96DI7 | 155589.34 | 0 |
| SNRNP48 | Q6IEG0 | 0 | 0 |
| SNRNP70 | P08621 | 0 | 0 |
| SNRPA | P09012 | 245222.56 | 0 |
| SNRPA1 | P09661 | 267908.2 | 0 |
| SNRPB | P14678-2 | 0 | 0 |
| SNRPB2 | P08579 | 0 | 0 |
| SNRPC | P09234 | 0 | 0 |
| SNRPD1 | P62314 | 190789.73 | 83537.05 |
| SNRPD2 | P62316 | 192787.025 | 388327.86 |
| SNRPD3 | P62318-2 | 534979.8 | 892220.15 |
| SNRPE | P62304 | 76205.09 | 79968 |

| Gene | ID | s4_44 | s4_45 |
| --- | --- | --- | --- |
| SNRPF | P62306 | 0 | 0 |
| SNRPGP15 | A8MWD9 | 224319.255 | 0 |
| SNTA1 | Q13424 | 170568.895 | 66521.305 |
| SNTB1 | Q13884 | 336950.383 | 57020.97 |
| SNTB2 | Q13425 | 0 | 0 |
| SNU13 | P55769 | 0 | 0 |
| SNW1 | Q13573 | 241311.24 | 82237.375 |
| SNX1 | Q13596-2 | 0 | 0 |
| SNX12 | Q9UMY4-1 | 161398.53 | 0 |
| SNX17 | Q15036-2 | 107342.73 | 0 |
| SNX18 | Q96RF0-2 | 0 | 0 |
| SNX2 | O60749 | 0 | 0 |
| SNX2 | O60749-2 | 0 | 0 |
| SNX27 | Q96L92-3 | 0 | 0 |
| SNX3 | O60493 | 0 | 0 |
| SNX30 | Q5VWJ9 | 0 | 0 |
| SNX4 | O95219-2 | 0 | 0 |
| SNX5 | Q9Y5X3 | 0 | 0 |
| SNX6 | Q9UNH7 | 215617.06 | 270913.94 |
| SNX6 | Q9UNH7-2 | 0 | 0 |
| SNX8 | Q9Y5X2 | 0 | 0 |
| SNX9 | Q9Y5X1 | 215622.06 | 63123.258 |
| SOAT1 | P35610-2 | 0 | 0 |
| SOD1 | P00441 | 255362.83 | 0 |
| SOD2 | P04179 | 412976.9 | 0 |
| SOD2 | P04179-3 | 0 | 0 |
| SOD3 | P08294 | 0 | 0 |
| SON | P18583-2 | 101768.77 | 117194.94 |
| SORBS1 | Q9BX66-2 | 0 | 0 |
| SORBS1 | Q9BX66-10 | 87482.266 | 100139.35 |
| SORBS1 | Q9BX66-11 | 86896.445 | 97603.96 |
| SORBS1 | Q9BX66-6 | 90878.36 | 98183.28 |
| SORBS2 | O94875-11 | 0 | 0 |
| SORBS2 | O94875-10 | 0 | 0 |
| SORBS3 | O60504-2 | 0 | 0 |
| SORBS3 | O60504 | 0 | 0 |
| SORCS2 | Q96PQ0 | 0 | 0 |
| SORD | Q00796 | 197521.22 | 0 |
| SORD | Q00796-2 | 0 | 0 |
| SORT1 | Q99523-2 | 0 | 0 |
| SOS2 | Q07890-2 | 0 | 0 |
| SOX5 | P35711-2 | 0 | 0 |
| SOX6 | P35712-2 | 0 | 0 |

| Gene | ID | s4_44 | s4_45 |
| --- | --- | --- | --- |
| SOX9 | P48436 | 0 | 0 |
| SP1 | P08047-3 | 0 | 0 |
| SP2 | Q02086-2 | 0 | 0 |
| SP3 | Q02447-2 | 0 | 0 |
| SP3 | Q02447 | 0 | 0 |
| SP4 | Q02446 | 0 | 0 |
| SPAG7 | O75391 | 0 | 0 |
| SPAG9 | O60271 | 91027.984 | 0 |
| SPAG9 | O60271-4 | 0 | 0 |
| SPARC | P09486 | 316708.12 | 0 |
| SPART | Q8N0X7 | 0 | 0 |
| SPAST | Q9UBP0-2 | 0 | 0 |
| SPATA5 | Q8NB90-2 | 0 | 0 |
| SPATA8 | Q6RVD6 | 0 | 0 |
| SPATS2 | Q86XZ4 | 0 | 0 |
| SPATS2L | Q9NUQ6-3 | 129984.754 | 52316.562 |
| SPC24 | Q8NBT2 | 0 | 0 |
| SPC25 | Q9HBM1 | 0 | 0 |
| SPCS1 | Q9Y6A9 | 0 | 0 |
| SPCS2 | Q15005 | 0 | 0 |
| SPCS3 | P61009 | 0 | 0 |
| SPECC1L | Q69YQ0-2 | 0 | 0 |
| SPEG | Q15772-1 | 70844.66 | 61125.32 |
| SPG21 | Q9NZD8-2 | 0 | 0 |
| SPG7 | Q9UQ90-2 | 0 | 0 |
| SPHKAP | Q2M3C7-2 | 0 | 0 |
| SPIN1 | Q9Y657 | 0 | 0 |
| SPIN3 | Q5JUX0 | 0 | 0 |
| SPINDOC | Q9BUA3 | 0 | 0 |
| SPNS1 | Q9H2V7-2 | 0 | 0 |
| SPP1 | P10451-4 | 0 | 0 |
| SPP1 | P10451-5 | 0 | 0 |
| SPR | P35270 | 0 | 0 |
| SPRYD4 | Q8WW59 | 0 | 0 |
| SPTA1 | P02549-2 | 183408.5 | 80372.9 |
| SPTAN1 | Q13813-2 | 1406392.9 | 1674896.9 |
| SPTAN1 | Q13813-3 | 1576603.252 | 1854907.204 |
| SPTB | P11277-2 | 558387.593 | 549710.228 |
| SPTBN1 | Q01082 | 965949.34 | 877502.845 |
| SPTBN2 | O15020-2 | 308062.03 | 0 |
| SPTLC1 | O15269 | 0 | 0 |
| SPTLC2 | O15270 | 0 | 0 |
| SQOR | Q9Y6N5 | 0 | 0 |

| Gene | ID | s4_44 | s4_45 |
| --- | --- | --- | --- |
| SQSTM1 | Q13501 | 0 | 0 |
| SRC | P12931-2 | 0 | 0 |
| SREK1 | Q8WXA9-2 | 122102.42 | 0 |
| SRGAP2 | O75044 | 0 | 0 |
| SRGAP3 | O43295-2 | 0 | 0 |
| SRI | P30626-2 | 175242.83 | 39220.4 |
| SRL | Q86TD4 | 2349627.152 | 2878844.8 |
| SRM | P19623 | 399402.4 | 369897.47 |
| SRP14 | P37108 | 1910178.6 | 0 |
| SRP19 | P09132 | 318898 | 0 |
| SRP54 | P61011 | 130232.52 | 0 |
| SRP68 | Q9UHB9-4 | 402842.3 | 0 |
| SRP68 | Q9UHB9-2 | 0 | 0 |
| SRP72 | O76094 | 129046.734 | 0 |
| SRP9 | P49458 | 0 | 0 |
| SRPK1 | Q96SB4-3 | 0 | 0 |
| SRPK2 | P78362-2 | 0 | 0 |
| SRPRA | P08240-2 | 0 | 0 |
| SRPRB | Q9Y5M8 | 0 | 0 |
| SRPX | P78539-2 | 0 | 0 |
| SRPX2 | O60687 | 0 | 0 |
| SRR | Q9GZT4 | 0 | 0 |
| SRRM1 | Q8IYB3-2 | 195624.83 | 0 |
| SRRM2 | Q9UQ35 | 0 | 0 |
| SRRT | Q9BXP5-2 | 0 | 0 |
| SRSF1 | Q07955 | 0 | 0 |
| SRSF10 | O75494-2 | 773849.56 | 0 |
| SRSF11 | Q05519-2 | 112647.555 | 336865.78 |
| SRSF12 | Q8WXF0 | 0 | 0 |
| SRSF2 | Q01130-2 | 0 | 349765.25 |
| SRSF3 | P84103-2 | 796875.75 | 1425248.9 |
| SRSF4 | Q08170 | 0 | 0 |
| SRSF5 | Q13243 | 216886.3 | 0 |
| SRSF6 | Q13247-3 | 0 | 0 |
| SRSF7 | Q16629-2 | 625815.4 | 1559709.2 |
| SRSF9 | Q13242 | 0 | 0 |
| SS18 | Q15532-2 | 0 | 0 |
| SSB | P05455 | 958674.6 | 1446354.2 |
| SSBP1 | Q04837 | 533585.56 | 283506.1 |
| SSBP2 | P81877-2 | 0 | 0 |
| SSBP2 | P81877-4 | 0 | 0 |
| SSBP3 | Q9BWW4-2 | 0 | 0 |
| SSC5D | A1L4H1 | 0 | 0 |

| Gene | ID | s4_44 | s4_45 |
| --- | --- | --- | --- |
| SSPN | Q14714-3 | 0 | 0 |
| SSR1 | P43307 | 336067.94 | 110045.234 |
| SSR3 | Q9UNL2-2 | 0 | 0 |
| SSR4 | P51571 | 0 | 0 |
| SSRP1 | Q08945 | 320882.16 | 0 |
| SSU72 | Q9NP77 | 0 | 0 |
| ST13 | P50502 | 220091.98 | 195841.88 |
| STAB1 | Q9NY15 | 0 | 0 |
| STAC3 | Q96MF2-2 | 0 | 0 |
| STAC3 | Q96MF2 | 0 | 0 |
| STAG1 | Q8WVM7-2 | 0 | 0 |
| STAG2 | Q8N3U4-2 | 0 | 0 |
| STAM | Q92783-2 | 91367.78 | 71133.29 |
| STAM2 | O75886 | 0 | 0 |
| STAMBP | O95630 | 0 | 0 |
| STARD3 | Q14849-2 | 0 | 0 |
| STARD7 | Q9NQZ5 | 0 | 0 |
| STAT1 | P42224 | 0 | 0 |
| STAT3 | P40763-2 | 124687.164 | 0 |
| STAT5A | P42229-2 | 0 | 0 |
| STAT6 | P42226 | 0 | 0 |
| STATH | P02808 | 0 | 0 |
| STAU1 | O95793-2 | 0 | 0 |
| STAU2 | Q9NUL3-2 | 0 | 0 |
| STBD1 | O95210 | 161111.55 | 0 |
| STEAP3 | Q658P3-2 | 0 | 0 |
| STEAP4 | Q687X5-2 | 0 | 0 |
| STIM1 | Q13586-2 | 66970.336 | 52515.965 |
| STIM2 | Q9P246-2 | 0 | 80070.65 |
| STING1 | Q86WV6 | 0 | 0 |
| STIP1 | P31948-2 | 1137620.4 | 682262.25 |
| STK10 | O94804 | 0 | 0 |
| STK11IP | Q8N1F8 | 0 | 0 |
| STK24 | Q9Y6E0-2 | 0 | 0 |
| STK25 | O00506 | 0 | 0 |
| STK25 | O00506-2 | 0 | 0 |
| STK26 | Q9P289 | 0 | 0 |
| STK3 | Q13188-2 | 0 | 0 |
| STK38 | Q15208 | 0 | 0 |
| STK38L | Q9Y2H1 | 0 | 0 |
| STK39 | Q9UEW8-2 | 0 | 0 |
| STK4 | Q13043-2 | 0 | 0 |
| STMN1 | P16949-2 | 0 | 0 |

| Gene | ID | s4_44 | s4_45 |
| --- | --- | --- | --- |
| STOM | P27105 | 0 | 31954.717 |
| STOML2 | Q9UJZ1-2 | 0 | 0 |
| STOML2 | Q9UJZ1 | 84188.44 | 103091.17 |
| STON1 | Q9Y6Q2-2 | 0 | 0 |
| STRAP | Q9Y3F4-2 | 263413.24 | 435698.84 |
| STRBP | Q96SI9-2 | 134293.62 | 0 |
| STRIP1 | Q5VSL9-2 | 0 | 0 |
| STRIP1 | Q5VSL9 | 0 | 0 |
| STRN | O43815 | 127659.555 | 43073.656 |
| STRN3 | Q13033-2 | 55042.51 | 57334.223 |
| STRN4 | Q9NRL3-3 | 0 | 0 |
| STS | P08842 | 0 | 0 |
| STT3A | P46977 | 60710.594 | 91039.23 |
| STT3B | Q8TCJ2 | 0 | 0 |
| STUB1 | Q9UNE7 | 0 | 0 |
| STX12 | Q86Y82 | 0 | 0 |
| STX16 | O14662-2 | 0 | 0 |
| STX18 | Q9P2W9 | 0 | 0 |
| STX2 | P32856-2 | 0 | 0 |
| STX4 | Q12846-2 | 0 | 0 |
| STX5 | Q13190-2 | 0 | 0 |
| STX7 | O15400-2 | 233653.73 | 0 |
| STX8 | Q9UNK0 | 0 | 0 |
| STXBP1 | P61764-2 | 0 | 0 |
| STXBP3 | O00186 | 0 | 0 |
| STYX | Q8WUJ0 | 0 | 0 |
| SUB1 | P53999 | 0 | 0 |
| SUCLA2 | Q9P2R7-2 | 204211.1 | 0 |
| SUCLG1 | P53597 | 251103.77 | 353588.88 |
| SUCLG2 | Q96I99 | 174893.47 | 0 |
| SUDS3 | Q9H7L9 | 0 | 0 |
| SUFU | Q9UMX1 | 0 | 0 |
| SUGP2 | Q8IX01-3 | 0 | 0 |
| SUGP2 | Q8IX01 | 61300.03 | 60358.71 |
| SUGP2 | Q8IX01-4 | 0 | 0 |
| SUGT1 | Q9Y2Z0-2 | 148655.31 | 199595.17 |
| SULF1 | Q8IWU6 | 0 | 0 |
| SULF2 | Q8IWU5-2 | 0 | 0 |
| SULT1A1 | P50225 | 0 | 0 |
| SULT1B1 | O43704 | 0 | 0 |
| SULT1E1 | P49888 | 64825.098 | 0 |
| SULT2B1 | O00204-2 | 0 | 0 |
| SUMF2 | Q8NBJ7-2 | 0 | 0 |

| Gene | ID | s4_44 | s4_45 |
|---|---|---|---|
| SUMO1 | P63165 | 0 | 0 |
| SUMO3 | P55854-2 | 0 | 0 |
| SUN1 | O94901-5 | 40303.047 | 35516.57 |
| SUN1 | O94901-8 | 116946.67 | 123582.96 |
| SUN2 | Q9UH99-2 | 0 | 0 |
| SUN2 | Q9UH99 | 66535.03 | 82478.055 |
| SUOX | P51687 | 0 | 0 |
| SUPT16H | Q9Y5B9 | 244290.97 | 0 |
| SUPT4H1 | P63272 | 0 | 0 |
| SUPT5H | O00267 | 89162.46 | 0 |
| SUPT6H | Q7KZ85 | 0 | 0 |
| SUPV3L1 | Q8IYB8 | 0 | 0 |
| SURF1 | Q15526 | 0 | 0 |
| SURF4 | O15260-2 | 272270.477 | 69533.95 |
| SUZ12 | Q15022 | 0 | 0 |
| SVEP1 | Q4LDE5 | 0 | 0 |
| SVIL | O95425-3 | 438747.5 | 0 |
| SVIL | O95425 | 91419.01 | 91798.87 |
| SWAP70 | Q9UH65 | 0 | 0 |
| SYAP1 | Q96A49 | 0 | 0 |
| SYF2 | O95926-2 | 0 | 0 |
| SYMPK | Q92797 | 0 | 0 |
| SYNC | Q9H7C4 | 83382.19 | 73217.914 |
| SYNCRIP | O60506 | 507411.12 | 905123.6 |
| SYNCRIP | O60506-3 | 0 | 0 |
| SYNE1 | Q8NF91 | 194230.93 | 58751.56 |
| SYNE2 | Q8WXH0-2 | 35683.082 | 33756.387 |
| SYNE3 | Q6ZMZ3-2 | 0 | 0 |
| SYNJ2BP | P57105 | 93317.87 | 103893.88 |
| SYNM | O15061-2 | 410434.79 | 211645.62 |
| SYNM | O15061 | 247418.67 | 207741.33 |
| SYNPO | Q8N3V7 | 0 | 64491.832 |
| SYNPO | Q8N3V7-2 | 0 | 64679.723 |
| SYNPO2 | Q9UMS6-5 | 0 | 0 |
| SYNPO2 | Q9UMS6 | 96970.66 | 114164.74 |
| SYNPO2 | Q9UMS6-2 | 102342.95 | 114881.48 |
| SYNPO2L | Q9H987 | 226961.725 | 158057.45 |
| SYNPO2L | Q9H987-2 | 140081.9 | 158717.89 |
| SYNRG | Q9UMZ2-3 | 0 | 0 |
| SYNRG | Q9UMZ2-5 | 0 | 0 |
| SYPL1 | Q16563-2 | 0 | 0 |
| SYPL1 | Q16563 | 0 | 0 |
| SYPL2 | Q5VXT5 | 103797.98 | 0 |

| Gene | ID | s4_44 | s4_45 |
| --- | --- | --- | --- |
| SYPL2 | Q5VXT5-2 | 0 | 0 |
| SYT7 | O43581-3 | 0 | 0 |
| SYVN1 | Q86TM6-2 | 0 | 0 |
| TAB1 | Q15750 | 0 | 0 |
| TAB1 | Q15750-2 | 0 | 0 |
| TAB2 | Q9NYJ8-2 | 0 | 0 |
| TACC1 | O75410-2 | 0 | 0 |
| TACC2 | O95359-3 | 0 | 0 |
| TACC2 | O95359 | 56304.8 | 0 |
| TACO1 | Q9BSH4 | 100181.07 | 0 |
| TACSTD2 | P09758 | 0 | 0 |
| TAF10 | Q12962 | 0 | 0 |
| TAF15 | Q92804-2 | 0 | 0 |
| TAF4 | O00268 | 0 | 0 |
| TAF5 | Q15542-2 | 0 | 0 |
| TAF6 | P49848-2 | 0 | 0 |
| TAF7 | Q15545 | 0 | 0 |
| TAF9 | Q16594 | 0 | 0 |
| TAGLN | Q01995 | 125892.76 | 0 |
| TAGLN2 | P37802-2 | 439831.88 | 630297.2 |
| TALDO1 | P37837 | 0 | 0 |
| TANC2 | Q9HCD6-2 | 0 | 0 |
| TAOK1 | Q7L7X3-3 | 0 | 0 |
| TAP1 | Q03518 | 0 | 0 |
| TAPT1 | Q6NXT6-2 | 0 | 0 |
| TARDBP | Q13148 | 249646.56 | 0 |
| TARS1 | P26639 | 256558.61 | 0 |
| TARS2 | Q9BW92-2 | 0 | 0 |
| TARS3 | A2RTX5-2 | 213678.05 | 0 |
| TASOR | Q9UK61-3 | 0 | 0 |
| TASOR2 | Q5VWN6-2 | 0 | 0 |
| TATDN1 | Q6P1N9 | 0 | 0 |
| TATDN3 | Q17R31-2 | 0 | 0 |
| TAX1BP3 | O14907 | 0 | 0 |
| TBC1D10B | Q4KMP7 | 0 | 0 |
| TBC1D13 | Q9NVG8 | 164496.84 | 0 |
| TBC1D15 | Q8TC07-2 | 0 | 0 |
| TBC1D17 | Q9HA65-2 | 0 | 0 |
| TBC1D23 | Q9NUY8-2 | 68378.75 | 0 |
| TBC1D24 | Q9ULP9-2 | 0 | 0 |
| TBC1D2B | Q9UPU7 | 0 | 0 |
| TBC1D31 | Q96DN5-2 | 0 | 0 |
| TBC1D4 | O60343-2 | 0 | 0 |

| Gene | ID | s4_44 | s4_45 |
| --- | --- | --- | --- |
| TBC1D9B | Q66K14-2 | 0 | 0 |
| TBCA | O75347 | 0 | 312466.38 |
| TBCB | Q99426 | 210054.23 | 0 |
| TBCC | Q15814 | 0 | 0 |
| TBCD | Q9BTW9-4 | 0 | 0 |
| TBCE | Q15813-2 | 146474.3 | 0 |
| TBCEL | Q5QJ74 | 0 | 0 |
| TBL1X | O60907 | 0 | 0 |
| TBL1X | O60907-2 | 0 | 0 |
| TBL1XR1 | Q9BZK7 | 58699.867 | 68090.484 |
| TBL1Y | Q9BQ87 | 0 | 0 |
| TBL2 | Q9Y4P3 | 0 | 0 |
| TBL3 | Q12788 | 0 | 0 |
| TBP | P20226-2 | 0 | 0 |
| TBPL1 | P62380 | 0 | 0 |
| TBRG4 | Q969Z0-2 | 0 | 0 |
| TBX15 | Q96SF7-2 | 0 | 0 |
| TBX15 | Q96SF7 | 0 | 0 |
| TBX18 | O95935 | 0 | 0 |
| TBX21 | Q9UL17 | 0 | 0 |
| TBX3 | O15119-2 | 0 | 0 |
| TBX4 | P57082-2 | 0 | 0 |
| TCAF1 | Q9Y4C2-2 | 223748.83 | 0 |
| TCAP | O15273 | 0 | 0 |
| TCEA1 | P23193 | 0 | 0 |
| TCEA2 | Q15560-2 | 0 | 0 |
| TCEA3 | O75764 | 0 | 0 |
| TCEAL3 | Q969E4 | 0 | 0 |
| TCEAL5 | Q5H9L2 | 0 | 0 |
| TCERG1 | O14776-2 | 0 | 0 |
| TCF12 | Q99081-3 | 0 | 0 |
| TCF12 | Q99081-2 | 0 | 0 |
| TCF20 | Q9UGU0-2 | 0 | 0 |
| TCF25 | Q9BQ70 | 0 | 0 |
| TCF3 | P15923-2 | 0 | 0 |
| TCF4 | P15884-12 | 0 | 0 |
| TCF4 | P15884-10 | 0 | 0 |
| TCF7L1 | Q9HCS4 | 0 | 0 |
| TCF7L2 | Q9NQB0-16 | 0 | 0 |
| TCOF1 | Q13428-2 | 0 | 0 |
| TCP1 | P17987 | 1460167.75 | 1161342.09 |
| TCTN2 | Q96GX1-2 | 0 | 0 |
| TDP2 | O95551-2 | 0 | 0 |

| Gene | ID | s4_44 | s4_45 |
| --- | --- | --- | --- |
| TDRD3 | Q9H7E2-2 | 0 | 0 |
| TEAD1 | P28347 | 0 | 0 |
| TEAD2 | Q15562-2 | 0 | 0 |
| TEAD3 | Q99594 | 0 | 0 |
| TECR | Q9NZ01 | 0 | 0 |
| TECRL | Q5HYJ1 | 0 | 0 |
| TELO2 | Q9Y4R8 | 0 | 0 |
| TENM3 | Q9P273 | 0 | 0 |
| TENM4 | Q6N022 | 0 | 0 |
| TERF2 | Q15554 | 0 | 0 |
| TERF2IP | Q9NYB0 | 0 | 0 |
| TES | Q9UGI8 | 0 | 0 |
| TES | Q9UGI8-2 | 0 | 0 |
| TEX10 | Q9NXF1-2 | 35366.47 | 26986.186 |
| TEX264 | Q9Y6I9 | 0 | 0 |
| TEX35 | Q5T0J7 | 0 | 0 |
| TF | P02787 | 1080699.5 | 2545779.5 |
| TFAM | Q00059 | 0 | 0 |
| TFAP2A | P05549-5 | 0 | 0 |
| TFAP4 | Q01664 | 0 | 0 |
| TFCP2 | Q12800-4 | 139485.9 | 0 |
| TFCP2 | Q12800-2 | 0 | 0 |
| TFDP1 | Q14186-2 | 0 | 0 |
| TFG | Q92734-2 | 284049.54 | 404108.414 |
| TFRC | P02786 | 105373.891 | 0 |
| TGFB1I1 | O43294 | 34073.84 | 0 |
| TGFB2 | P61812-2 | 0 | 0 |
| TGFBI | Q15582 | 361044.175 | 148665.145 |
| TGM1 | P22735 | 0 | 0 |
| TGM1 | P22735-2 | 0 | 0 |
| TGM2 | P21980 | 153687.965 | 258775.6 |
| TGM3 | Q08188 | 0 | 0 |
| THAP11 | Q96EK4 | 0 | 0 |
| THAP4 | Q8WY91-2 | 0 | 0 |
| THBS1 | P07996 | 233121.48 | 91318.05 |
| THBS2 | P35442 | 0 | 0 |
| THBS3 | P49746 | 0 | 0 |
| THBS4 | P35443 | 185112.525 | 403757.814 |
| THEM6 | Q8WUY1 | 0 | 0 |
| THG1L | Q9NWX6 | 0 | 0 |
| THNSL1 | Q8IYQ7 | 0 | 0 |
| THOC1 | Q96FV9 | 0 | 0 |
| THOC2 | Q8NI27 | 0 | 0 |

| Gene | ID | s4_44 | s4_45 |
| --- | --- | --- | --- |
| THOC3 | Q96J01 | 0 | 0 |
| THOC5 | Q13769 | 0 | 0 |
| THOC6 | Q86W42 | 0 | 0 |
| THOC6 | Q86W42-3 | 0 | 0 |
| THOC7 | Q6I9Y2 | 0 | 0 |
| THOP1 | P52888 | 154767.08 | 0 |
| THRAP3 | Q9Y2W1 | 0 | 0 |
| THSD4 | Q6ZMP0 | 0 | 0 |
| THSD4 | Q6ZMP0-4 | 0 | 0 |
| THUMPD1 | Q9NXG2 | 0 | 0 |
| THUMPD3 | Q9BV44 | 0 | 0 |
| THY1 | P04216 | 0 | 0 |
| THYN1 | Q9P016 | 0 | 0 |
| TIA1 | P31483 | 0 | 0 |
| TIA1 | P31483-2 | 166985.89 | 0 |
| TIAL1 | Q01085-2 | 187673.72 | 0 |
| TICAM2 | Q86XR7-2 | 389757.586 | 94098.3 |
| TIGAR | Q9NQ88 | 0 | 0 |
| TIMM13 | Q9Y5L4 | 0 | 0 |
| TIMM17B | O60830-2 | 0 | 37248.574 |
| TIMM21 | Q9BVV7 | 0 | 0 |
| TIMM22 | Q9Y584 | 0 | 0 |
| TIMM23 | O14925 | 48018.67 | 55132.906 |
| TIMM44 | O43615 | 0 | 0 |
| TIMM50 | Q3ZCQ8-2 | 58368.188 | 70968.73 |
| TIMM8A | O60220 | 0 | 0 |
| TIMMDC1 | Q9NPL8 | 0 | 0 |
| TIMP2 | P16035 | 0 | 0 |
| TINAGL1 | Q9GZM7 | 0 | 0 |
| TIPRL | O75663 | 202864.95 | 0 |
| TIPRL | O75663-2 | 0 | 0 |
| TJAP1 | Q5JTD0-2 | 0 | 0 |
| TJP1 | Q07157-2 | 141771.95 | 59090.746 |
| TKFC | Q3LXA3 | 142724.75 | 0 |
| TKT | P29401-2 | 543602.56 | 814075.4 |
| TLDC2 | A0PJX2 | 0 | 0 |
| TLE1 | Q04724 | 0 | 0 |
| TLE3 | Q04726-2 | 0 | 0 |
| TLE5 | Q08117-2 | 0 | 0 |
| TLK2 | Q86UE8-2 | 0 | 0 |
| TLN1 | Q9Y490 | 497803.35 | 760066.47 |
| TLN2 | Q9Y4G6 | 523507.393 | 734397.36 |
| TM6SF1 | Q9BZW5 | 0 | 0 |

| Gene | ID | s4_44 | s4_45 |
| --- | --- | --- | --- |
| TM7SF2 | O76062-2 | 0 | 0 |
| TM9SF1 | O15321-2 | 0 | 0 |
| TM9SF2 | Q99805 | 74380.1 | 41200.45 |
| TM9SF3 | Q9HD45 | 0 | 0 |
| TM9SF4 | Q92544 | 0 | 0 |
| TMA16 | Q96EY4 | 0 | 0 |
| TMBIM6 | P55061-2 | 0 | 0 |
| TMCC1 | O94876 | 0 | 0 |
| TMCO1 | Q9UM00-1 | 0 | 0 |
| TMED1 | Q13445 | 0 | 0 |
| TMED10 | P49755 | 422320.515 | 179578.32 |
| TMED2 | Q15363 | 211529.01 | 145315.18 |
| TMED3 | Q9Y3Q3 | 0 | 0 |
| TMED4 | Q7Z7H5-3 | 214312.64 | 68781.64 |
| TMED5 | Q9Y3A6 | 0 | 0 |
| TMED9 | Q9BVK6 | 269049.486 | 108150.129 |
| TMEM101 | Q96IK0 | 0 | 0 |
| TMEM109 | Q9BVC6 | 0 | 0 |
| TMEM11 | P17152 | 0 | 0 |
| TMEM115 | Q12893 | 0 | 0 |
| TMEM119 | Q4V9L6 | 0 | 0 |
| TMEM120A | Q9BXJ8-2 | 0 | 0 |
| TMEM120B | A0PK00 | 0 | 0 |
| TMEM126A | Q9H061 | 0 | 0 |
| TMEM126B | Q8IUX1-2 | 0 | 0 |
| TMEM128 | Q5BJH2 | 0 | 0 |
| TMEM131 | Q92545 | 0 | 0 |
| TMEM143 | Q96AN5 | 0 | 0 |
| TMEM147 | Q9BVK8-2 | 0 | 0 |
| TMEM14C | Q9P0S9 | 0 | 0 |
| TMEM159 | Q96B96-2 | 0 | 0 |
| TMEM165 | Q9HC07 | 0 | 0 |
| TMEM167A | Q8TBQ9 | 0 | 0 |
| TMEM168 | Q9H0V1-2 | 0 | 0 |
| TMEM186 | Q96B77 | 0 | 0 |
| TMEM192 | Q8IY95-2 | 0 | 0 |
| TMEM199 | Q8N511 | 0 | 0 |
| TMEM201 | Q5SNT2-2 | 0 | 0 |
| TMEM205 | Q6UW68 | 0 | 0 |
| TMEM209 | Q96SK2-2 | 0 | 0 |
| TMEM214 | Q6NUQ4-2 | 0 | 0 |
| TMEM230 | Q96A57-2 | 0 | 0 |
| TMEM231 | Q9H6L2-2 | 0 | 0 |

| Gene | ID | s4_44 | s4_45 |
| --- | --- | --- | --- |
| TMEM245 | Q9H330 | 0 | 0 |
| TMEM256 | Q8N2U0 | 0 | 0 |
| TMEM260 | Q9NX78 | 0 | 0 |
| TMEM263 | Q8WUH6 | 0 | 37607.63 |
| TMEM30A | Q9NV96 | 0 | 0 |
| TMEM33 | P57088 | 0 | 0 |
| TMEM35A | Q53FP2 | 0 | 0 |
| TMEM38A | Q9H6F2 | 0 | 0 |
| TMEM38B | Q9NVV0 | 0 | 0 |
| TMEM39A | Q9NV64 | 0 | 0 |
| TMEM41B | Q5BJD5 | 0 | 0 |
| TMEM43 | Q9BTV4 | 536499.93 | 223926.22 |
| TMEM59L | Q9UK28 | 0 | 0 |
| TMEM65 | Q6PI78 | 0 | 0 |
| TMEM68 | Q96MH6 | 0 | 0 |
| TMEM70 | Q9BUB7-2 | 0 | 0 |
| TMEM9 | Q9P0T7 | 0 | 0 |
| TMLHE | Q9NVH6-2 | 0 | 0 |
| TMOD1 | P28289 | 1633695.12 | 794278.86 |
| TMOD2 | Q9NZR1 | 0 | 0 |
| TMOD3 | Q9NYL9 | 277235.56 | 0 |
| TMOD4 | Q9NZQ9 | 174804.2 | 0 |
| TMPO | P42166 | 932659.89 | 186438.17 |
| TMPO | P42167 | 924434.98 | 188795.906 |
| TMPPE | Q6ZT21-2 | 0 | 0 |
| TMSB10 | P63313 | 0 | 0 |
| TMSB15A | P0CG34 | 0 | 0 |
| TMSB4X | P62328 | 0 | 0 |
| TMTC3 | Q6ZXV5-2 | 0 | 0 |
| TMUB1 | Q9BVT8 | 0 | 0 |
| TMUB2 | Q71RG4-2 | 0 | 0 |
| TMX1 | Q9H3N1 | 0 | 0 |
| TMX2 | Q9Y320 | 0 | 0 |
| TMX3 | Q96JJ7 | 0 | 0 |
| TMX4 | Q9H1E5 | 45271.543 | 0 |
| TNC | P24821-2 | 0 | 0 |
| TNC | P24821 | 51685.996 | 84902.46 |
| TNC | P24821-4 | 51684.81 | 85261.516 |
| TNFAIP8 | O95379-2 | 0 | 0 |
| TNIK | Q9UKE5-3 | 86470.01 | 80160.555 |
| TNIP1 | Q15025-2 | 0 | 0 |
| TNKS1BP1 | Q9C0C2 | 65943.73 | 57221.402 |
| TNMD | Q9H2S6-2 | 0 | 0 |

| Gene | ID | s4_44 | s4_45 |
|---|---|---|---|
| TNMD | Q9H2S6-3 | 0 | 165748.77 |
| TNN | Q9UQP3 | 0 | 0 |
| TNNC1 | P63316 | 2636677 | 4003355.5 |
| TNNC2 | P02585 | 16931545.73 | 17516846 |
| TNNI1 | P19237 | 1462915.812 | 5712948.836 |
| TNNI2 | P48788-2 | 7112415.76 | 7349898.55 |
| TNNT1 | P13805-2 | 737601.5 | 2329435.5 |
| TNNT2 | P45379-10 | 1310474.132 | 1338158.4 |
| TNNT3 | P45378-2 | 27900494.95 | 10163876.3 |
| TNNT3 | P45378-4 | 24110621.53 | 10159479.38 |
| TNNT3 | P45378-5 | 28179780 | 10061069 |
| TNNT3 | P45378-6 | 28374234.5 | 10163876.7 |
| TNPO1 | Q92973-2 | 277162.722 | 0 |
| TNPO2 | O14787-2 | 150661.8 | 0 |
| TNPO3 | Q9Y5L0-3 | 0 | 0 |
| TNPO3 | Q9Y5L0-1 | 0 | 0 |
| TNRC6B | Q9UPQ9-1 | 0 | 0 |
| TNRC6C | Q9HCJ0-2 | 0 | 0 |
| TNS1 | Q9HBL0 | 48494.44 | 52215.816 |
| TNS2 | Q63HR2-4 | 0 | 0 |
| TNS2 | Q63HR2-2 | 0 | 0 |
| TNS3 | Q68CZ2 | 0 | 62233.17 |
| TNXB | P22105-1 | 221895.04 | 73827.7 |
| TOLLIP | Q9H0E2 | 139441.66 | 0 |
| TOM1 | O60784 | 0 | 0 |
| TOM1 | O60784-2 | 0 | 0 |
| TOM1L2 | Q6ZVM7-3 | 0 | 0 |
| TOMM20 | Q15388 | 0 | 0 |
| TOMM22 | Q9NS69 | 182960.83 | 236037.81 |
| TOMM34 | Q15785 | 0 | 0 |
| TOMM40 | O96008-2 | 0 | 0 |
| TOMM40 | O96008 | 126805.25 | 134907.94 |
| TOMM40L | Q969M1-2 | 0 | 0 |
| TOMM6 | Q96B49 | 92534.734 | 105996.75 |
| TOMM7 | Q9P0U1 | 0 | 17149.814 |
| TOMM70 | O94826 | 247807.62 | 76699.836 |
| TONSL | Q96HA7-2 | 0 | 0 |
| TOP1 | P11387 | 106732.2 | 0 |
| TOP2A | P11388-2 | 0 | 0 |
| TOP2B | Q02880-2 | 174118.9 | 0 |
| TOR1AIP1 | Q5JTV8-3 | 0 | 62067.527 |
| TOR1AIP2 | Q8NFQ8 | 0 | 0 |
| TOR1B | O14657 | 0 | 0 |

| Gene | ID | s4_44 | s4_45 |
|---|---|---|---|
| TOX4 | O94842-2 | 0 | 0 |
| TP53BP1 | Q12888-2 | 58163.832 | 68795.1 |
| TP53BP2 | Q13625-2 | 0 | 0 |
| TP53I3 | Q53FA7 | 179369.81 | 0 |
| TP53RK | Q96S44 | 0 | 0 |
| TPBG | Q13641 | 0 | 0 |
| TPD52 | P55327-2 | 0 | 0 |
| TPD52L1 | Q16890-5 | 0 | 0 |
| TPD52L1 | Q16890-2 | 0 | 0 |
| TPD52L2 | O43399-2 | 262287.7 | 1117771.635 |
| TPI1 | P60174-1 | 9931798.4 | 20305126.49 |
| TPM1 | P09493 | 7253963.61 | 18554623.1 |
| TPM1 | P09493-10 | 1806755.9 | 5090262.5 |
| TPM1 | P09493-5 | 2972705.2 | 9551359 |
| TPM1 | P09493-6 | 10141638 | 24649282 |
| TPM1 | P09493-9 | 2059820.5 | 7110272 |
| TPM1 | P09493-4 | 0 | 0 |
| TPM2 | P07951 | 5068536.746 | 8896982 |
| TPM2 | P07951-2 | 4790720.064 | 5901762.5 |
| TPM3 | P06753 | 4842407.195 | 19117970.99 |
| TPM3 | P06753-5 | 1869132.4 | 6635460 |
| TPM3 | P06753-6 | 5424860.5 | 11553846 |
| TPM4 | P67936 | 5395369.38 | 5128193.285 |
| TPMT | P51580 | 0 | 0 |
| TPP1 | O14773-2 | 161589.88 | 0 |
| TPP2 | P29144 | 314716.06 | 0 |
| TPPP | O94811 | 0 | 0 |
| TPPP3 | Q9BW30 | 1104250.1 | 2316146.2 |
| TPR | P12270 | 258360.46 | 166847.28 |
| TPRG1L | Q5T0D9-2 | 0 | 0 |
| TPRKB | Q9Y3C4-3 | 0 | 0 |
| TPSB2 | P20231 | 0 | 0 |
| TPT1 | P13693 | 397533.38 | 790043.4 |
| TRA2A | Q13595-3 | 167273.03 | 0 |
| TRA2A | Q13595-2 | 0 | 0 |
| TRA2B | P62995 | 884805.8 | 891658.4 |
| TRA2B | P62995-3 | 132374.69 | 142055.72 |
| TRAF6 | Q9Y4K3 | 0 | 0 |
| TRAFD1 | O14545 | 0 | 0 |
| TRAM1 | Q15629-2 | 0 | 0 |
| TRAM2 | Q15035 | 0 | 0 |
| TRAP1 | Q12931-2 | 224100.73 | 0 |
| TRAPPC11 | Q7Z392-3 | 0 | 0 |

| Gene | ID | s4_44 | s4_45 |
|---|---|---|---|
| TRAPPC12 | Q8WVT3 | 0 | 0 |
| TRAPPC2 | P0DI81 | 0 | 0 |
| TRAPPC2L | Q9UL33-2 | 0 | 0 |
| TRAPPC3 | O43617 | 0 | 0 |
| TRAPPC4 | Q9Y296 | 0 | 0 |
| TRAPPC6B | Q86SZ2 | 0 | 0 |
| TRAPPC9 | Q96Q05-2 | 0 | 0 |
| TRDN | Q13061 | 141707.891 | 55708.355 |
| TRERF1 | Q96PN7-4 | 0 | 0 |
| TREX2 | Q9BQ50-1 | 0 | 0 |
| TRIM16 | O95361 | 0 | 0 |
| TRIM2 | Q9C040-2 | 0 | 0 |
| TRIM21 | P19474 | 0 | 0 |
| TRIM24 | O15164 | 0 | 0 |
| TRIM24 | O15164-2 | 0 | 0 |
| TRIM25 | Q14258 | 0 | 0 |
| TRIM26 | Q12899 | 0 | 0 |
| TRIM28 | Q13263 | 776116.69 | 1163128.28 |
| TRIM29 | Q14134-2 | 0 | 0 |
| TRIM32 | Q13049 | 0 | 0 |
| TRIM33 | Q9UPN9-2 | 0 | 0 |
| TRIM33 | Q9UPN9 | 0 | 0 |
| TRIM54 | Q9BYV2 | 475427.78 | 0 |
| TRIM54 | Q9BYV2-2 | 0 | 0 |
| TRIM55 | Q9BYV6-2 | 878100.51 | 1194114.13 |
| TRIM58 | Q8NG06 | 0 | 0 |
| TRIM59 | Q8IWR1 | 0 | 0 |
| TRIM63 | Q969Q1 | 681683.583 | 46837 |
| TRIM65 | Q6PJ69 | 0 | 0 |
| TRIM72 | Q6ZMU5 | 2319943.34 | 2178489.33 |
| TRIO | O75962 | 138566.11 | 0 |
| TRIO | O75962-2 | 49944.277 | 0 |
| TRIOBP | Q9H2D6-2 | 0 | 0 |
| TRIOBP | Q9H2D6-3 | 0 | 0 |
| TRIP10 | Q15642 | 110739.65 | 0 |
| TRIP11 | Q15643-2 | 53908.023 | 57514.7 |
| TRIP12 | Q14669-2 | 67360.19 | 0 |
| TRIP13 | Q15645 | 0 | 0 |
| TRIP4 | Q15650 | 0 | 0 |
| TRIP6 | Q15654 | 44464.59 | 40691 |
| TRIQK | Q629K1 | 0 | 0 |
| TRMT1 | Q9NXH9-2 | 0 | 0 |
| TRMT10C | Q7L0Y3 | 0 | 0 |

| Gene | ID | s4_44 | s4_45 |
| --- | --- | --- | --- |
| TRMT11 | Q7Z4G4-2 | 0 | 0 |
| TRMT112 | Q9UI30 | 0 | 0 |
| TRMT1L | Q7Z2T5 | 0 | 0 |
| TRMT5 | Q32P41 | 0 | 0 |
| TRMT6 | Q9UJA5 | 0 | 0 |
| TRMT61A | Q96FX7 | 0 | 0 |
| TRMT9B | Q9P272 | 0 | 0 |
| TRNT1 | Q96Q11-2 | 0 | 0 |
| TRO | Q12816-2 | 0 | 0 |
| TRPC7 | Q9HCX4-2 | 0 | 0 |
| TRPS1 | Q9UHF7-2 | 0 | 0 |
| TRPT1 | Q86TN4-2 | 0 | 0 |
| TRPV4 | Q9HBA0-2 | 0 | 0 |
| TRRAP | Q9Y4A5-2 | 0 | 0 |
| TSC1 | Q92574-2 | 0 | 0 |
| TSC2 | P49815-2 | 0 | 0 |
| TSC22D1 | Q15714 | 0 | 0 |
| TSC22D1 | Q15714-2 | 0 | 0 |
| TSC22D1 | Q15714-3 | 0 | 0 |
| TSC22D2 | O75157-2 | 60357.848 | 0 |
| TSC22D3 | Q99576-3 | 0 | 0 |
| TSC22D4 | Q9Y3Q8 | 0 | 0 |
| TSFM | P43897 | 0 | 0 |
| TSG101 | Q99816 | 0 | 56117.09 |
| TSN | Q15631 | 198905.28 | 0 |
| TSNAX | Q99598 | 434012.78 | 0 |
| TSPAN14 | Q8NG11-2 | 0 | 0 |
| TSPAN18 | Q96SJ8 | 0 | 0 |
| TSPAN33 | Q86UF1 | 0 | 0 |
| TSPAN4 | O14817 | 0 | 0 |
| TSPAN6 | O43657 | 0 | 0 |
| TSPO | P30536 | 0 | 0 |
| TSPYL5 | Q86VY4 | 0 | 0 |
| TSR1 | Q2NL82 | 0 | 0 |
| TST | Q16762 | 0 | 0 |
| TSTA3 | Q13630 | 0 | 0 |
| TSTD1 | Q8NFU3-3 | 0 | 0 |
| TTC1 | Q99614 | 119681.81 | 0 |
| TTC14 | Q96N46 | 0 | 0 |
| TTC17 | Q96AE7-2 | 0 | 0 |
| TTC30B | Q8N4P2 | 0 | 0 |
| TTC37 | Q6PGP7 | 76842.49 | 0 |
| TTC38 | Q5R3I4 | 32204.01 | 0 |

| **Gene** | **ID** | **s4_44** | **s4_45** |
| --- | --- | ---: | ---: |
| TTC5 | Q8N0Z6 | 0 | 0 |
| TTC9C | Q8N5M4 | 0 | 0 |
| TTLL12 | Q14166 | 134724.19 | 0 |
| TTN | Q8WZ42-12 | 4346064.2 | 3623029.1 |
| TTN | Q8WZ42-13 | 4291165.2 | 3580192.4 |
| TTN | Q8WZ42-6 | 2752240.4 | 2358426.4 |
| TTN | Q8WZ42-10 | 919747.75 | 700489.94 |
| TTN | Q8WZ42-8 | 2335691.8 | 2050714.5 |
| TTR | P02766 | 906014.48 | 700357.44 |
| TTYH3 | Q9C0H2-2 | 0 | 0 |
| TUBA1A | Q71U36 | 13902452.54 | 15806982.18 |
| TUBA1B | P68363 | 10845063.17 | 13925112.4 |
| TUBA1C | Q9BQE3 | 10798132.42 | 14200245.46 |
| TUBA3C | P0DPH7 | 6490534.5 | 6630392.5 |
| TUBA3E | Q6PEY2 | 1846763.5 | 1945622.8 |
| TUBA4A | P68366 | 5811668.5 | 6580377.7 |
| TUBA4A | P68366-2 | 196352.36 | 176371.19 |
| TUBA8 | Q9NY65 | 5743366.75 | 5762942.76 |
| TUBB | P07437 | 9083859.36 | 8995791.8 |
| TUBB1 | Q9H4B7 | 65150.312 | 73468.914 |
| TUBB2A | Q13885 | 9384148.04 | 8548747.85 |
| TUBB2B | Q9BVA1 | 9089183.04 | 8281788.25 |
| TUBB3 | Q13509 | 6724830.19 | 6274110.25 |
| TUBB4A | P04350 | 4264937.34 | 6769997.81 |
| TUBB4B | P68371 | 6724694.22 | 7270153.68 |
| TUBB6 | Q9BUF5 | 1171547.96 | 3303341.61 |
| TUBB8 | Q3ZCM7 | 1699274.67 | 7718165.6 |
| TUBB8B | A6NNZ2 | 1946680 | 6403177 |
| TUBG1 | P23258 | 144764.128 | 0 |
| TUBGCP2 | Q9BSJ2-4 | 30161.05 | 42090.938 |
| TUBGCP3 | Q96CW5-2 | 45294.465 | 0 |
| TUBGCP5 | Q96RT8-2 | 0 | 0 |
| TUBGCP6 | Q96RT7-2 | 0 | 0 |
| TUFM | P49411 | 501656.27 | 1558760.24 |
| TUSC3 | Q13454-2 | 0 | 0 |
| TUT1 | Q9H6E5 | 0 | 0 |
| TUT4 | Q5TAX3 | 0 | 0 |
| TWF1 | Q12792 | 61850.617 | 0 |
| TWF1 | Q12792-4 | 0 | 0 |
| TWF2 | Q6IBS0 | 229271.11 | 361393.7 |
| TWIST1 | Q15672 | 0 | 0 |
| TXLNA | P40222 | 0 | 0 |
| TXLNB | Q8N3L3 | 650534.61 | 677012.82 |

| Gene | ID | s4_44 | s4_45 |
| --- | --- | --- | --- |
| TXN | P10599 | 551989.4 | 0 |
| TXN2 | Q99757 | 185026.48 | 0 |
| TXNDC12 | O95881 | 0 | 0 |
| TXNDC15 | Q96J42-2 | 0 | 0 |
| TXNDC17 | Q9BRA2 | 357113.28 | 621557.4 |
| TXNDC5 | Q8NBS9 | 676450.8 | 760818.8 |
| TXNDC5 | Q8NBS9-2 | 50299.125 | 54460.62 |
| TXNL1 | O43396 | 452755.88 | 294027.88 |
| TXNL4A | P83876 | 0 | 0 |
| TXNRD1 | Q16881-2 | 259500.89 | 362474.16 |
| TXNRD1 | Q16881 | 0 | 0 |
| TXNRD2 | Q9NNW7-2 | 0 | 0 |
| TYMP | P19971 | 0 | 0 |
| TYMS | P04818 | 0 | 0 |
| U2AF1L4 | Q8WU68-3 | 0 | 0 |
| U2AF1L5 | P0DN76 | 220348.86 | 1073126.795 |
| U2AF2 | P26368-2 | 546844.5 | 777737.4 |
| U2SURP | O15042-2 | 0 | 0 |
| UACA | Q9BZF9-2 | 0 | 0 |
| UAP1 | Q16222 | 0 | 0 |
| UBA1 | P22314-2 | 1096035 | 1113086.6 |
| UBA1 | P22314 | 60973.277 | 58798.227 |
| UBA2 | Q9UBT2 | 175196.56 | 0 |
| UBA3 | Q8TBC4-2 | 156844.83 | 0 |
| UBA5 | Q9GZZ9 | 217195.73 | 0 |
| UBA5 | Q9GZZ9-2 | 0 | 0 |
| UBA6 | A0AVT1 | 409909.44 | 0 |
| UBA6 | A0AVT1-2 | 0 | 0 |
| UBAC1 | Q9BSL1 | 0 | 0 |
| UBAC2 | Q8NBM4 | 0 | 0 |
| UBAP1 | Q9NZ09-2 | 0 | 0 |
| UBAP2 | Q5T6F2 | 72168.555 | 98041.89 |
| UBAP2 | Q5T6F2-2 | 0 | 0 |
| UBAP2L | Q14157-1 | 207983.98 | 93424.805 |
| UBAP2L | Q14157-5 | 86022.625 | 93424.85 |
| UBASH3B | Q8TF42 | 0 | 0 |
| UBE2A | P49459 | 84387.72 | 0 |
| UBE2B | P63146 | 81884.91 | 0 |
| UBE2C | O00762 | 0 | 0 |
| UBE2D1 | P51668 | 0 | 0 |
| UBE2D3 | P61077-2 | 838713.94 | 500638 |
| UBE2D4 | Q9Y2X8 | 0 | 0 |
| UBE2E1 | P51965 | 0 | 0 |

| Gene | ID | s4_44 | s4_45 |
| --- | --- | --- | --- |
| UBE2E3 | Q969T4 | 0 | 0 |
| UBE2G1 | P62253 | 113954.08 | 0 |
| UBE2G2 | P60604-2 | 48301.75 | 0 |
| UBE2H | P62256-2 | 0 | 0 |
| UBE2I | P63279 | 0 | 0 |
| UBE2K | P61086 | 0 | 0 |
| UBE2L3 | P68036-3 | 521862.72 | 886878.4 |
| UBE2L5 | A0A1B0GUS4 | 689461.4 | 667199.06 |
| UBE2L6 | O14933-2 | 0 | 0 |
| UBE2M | P61081 | 151745.11 | 0 |
| UBE2N | P61088 | 571447.4 | 2170511.8 |
| UBE2O | Q9C0C9 | 0 | 0 |
| UBE2Q1 | Q7Z7E8 | 0 | 0 |
| UBE2R2 | Q712K3 | 0 | 0 |
| UBE2S | Q16763 | 0 | 0 |
| UBE2V1 | Q13404-1 | 481100.06 | 0 |
| UBE2V2 | Q15819 | 471651.3 | 0 |
| UBE2Z | Q9H832-2 | 0 | 0 |
| UBE3A | Q05086-3 | 107625.84 | 0 |
| UBE3A | Q05086 | 0 | 0 |
| UBE3A | Q05086-2 | 0 | 0 |
| UBE3C | Q15386 | 0 | 0 |
| UBE4A | Q14139-2 | 132302.16 | 0 |
| UBE4B | O95155-2 | 0 | 0 |
| UBFD1 | O14562 | 0 | 0 |
| UBL4A | P11441 | 0 | 0 |
| UBL5 | Q9BZL1 | 0 | 0 |
| UBL7 | Q96S82 | 0 | 0 |
| UBLCP1 | Q8WVY7 | 0 | 0 |
| UBP1 | Q9NZI7-4 | 0 | 0 |
| UBQLN1 | Q9UMX0 | 627898.186 | 523134.76 |
| UBQLN2 | Q9UHD9 | 541789 | 522892.42 |
| UBQLN4 | Q9NRR5 | 618509.64 | 521668.76 |
| UBR1 | Q8IWV7 | 0 | 0 |
| UBR3 | Q6ZT12-4 | 0 | 0 |
| UBR4 | Q5T4S7-2 | 131635.97 | 0 |
| UBR5 | O95071-2 | 0 | 0 |
| UBR7 | Q8N806 | 0 | 0 |
| UBTD2 | Q8WUN7 | 0 | 0 |
| UBTF | P17480-2 | 115514.195 | 0 |
| UBXN1 | Q04323 | 137264.9 | 0 |
| UBXN1 | Q04323-2 | 0 | 0 |
| UBXN4 | Q92575 | 0 | 0 |

| Gene | ID | s4_44 | s4_45 |
| --- | --- | --- | --- |
| UBXN6 | Q9BZV1-2 | 191403.34 | 0 |
| UBXN7 | O94888 | 0 | 0 |
| UCHL1 | P09936 | 0 | 0 |
| UCHL3 | P15374 | 0 | 0 |
| UCHL5 | Q9Y5K5-2 | 98561.44 | 0 |
| UFC1 | Q9Y3C8 | 0 | 0 |
| UFD1 | Q92890-1 | 209709.27 | 0 |
| UFL1 | O94874 | 113016.51 | 0 |
| UFL1 | O94874-2 | 46014.426 | 50152.02 |
| UFM1 | P61960 | 659595.25 | 452462.56 |
| UFM1 | P61960-2 | 0 | 0 |
| UFSP2 | Q9NUQ7 | 0 | 0 |
| UGDH | O60701 | 435904.7 | 646557.94 |
| UGGT1 | Q9NYU2-2 | 184597.67 | 0 |
| UGP2 | Q16851 | 1339040.93 | 1907546.773 |
| UGP2 | Q16851-2 | 0 | 0 |
| UGT2B15 | P54855 | 0 | 0 |
| UHRF1 | Q96T88-2 | 0 | 0 |
| UHRF2 | Q96PU4 | 0 | 0 |
| ULBP3 | Q9BZM4 | 0 | 0 |
| UMOD | P07911-2 | 0 | 0 |
| UMPS | P11172 | 0 | 0 |
| UMPS | P11172-2 | 0 | 0 |
| UNC119 | Q13432-2 | 0 | 0 |
| UNC119B | A6NIH7 | 0 | 0 |
| UNC45A | Q9H3U1-2 | 0 | 0 |
| UNC45B | Q8IWX7 | 1176094 | 599133.75 |
| UNC45B | Q8IWX7-3 | 65984.24 | 59395.793 |
| UNC45B | Q8IWX7-2 | 0 | 0 |
| UNK | Q9C0B0 | 0 | 0 |
| UPF1 | Q92900-2 | 190344.095 | 77802.26 |
| UPF2 | Q9HAU5 | 0 | 0 |
| UPK1B | O75841 | 0 | 0 |
| UQCC2 | Q9BRT2 | 0 | 0 |
| UQCC3 | Q6UW78 | 0 | 0 |
| UQCR10 | Q9UDW1 | 0 | 0 |
| UQCR11 | O14957 | 0 | 0 |
| UQCRB | P14927 | 94787.44 | 107583.57 |
| UQCRC1 | P31930 | 765356.25 | 853261.67 |
| UQCRC2 | P22695 | 337418.39 | 776708.85 |
| UQCRFS1 | P47985 | 585305.68 | 554466.72 |
| UQCRFS1P1 | P0C7P4 | 538368.65 | 525561.29 |
| UQCRH | P07919 | 76697.59 | 79655.75 |

| Gene | ID | s4_44 | s4_45 |
| --- | --- | --- | --- |
| UQCRQ | O14949 | 0 | 0 |
| URI1 | O94763-2 | 0 | 0 |
| URM1 | Q9BTM9-2 | 0 | 0 |
| UROD | P06132 | 179539.53 | 0 |
| UROS | P10746 | 0 | 0 |
| USE1 | Q9NZ43-2 | 0 | 0 |
| USF1 | P22415 | 0 | 0 |
| USF1 | P22415-2 | 0 | 0 |
| USO1 | O60763 | 176263.52 | 326810.66 |
| USO1 | O60763-2 | 171613.36 | 319938.7 |
| USP10 | Q14694-2 | 0 | 0 |
| USP11 | P51784 | 0 | 0 |
| USP13 | Q92995-2 | 103882.51 | 0 |
| USP13 | Q92995 | 0 | 0 |
| USP14 | P54578 | 218570.45 | 727893.94 |
| USP15 | Q9Y4E8-2 | 126837.47 | 0 |
| USP19 | O94966-2 | 0 | 0 |
| USP2 | O75604 | 0 | 0 |
| USP22 | Q9UPT9-2 | 0 | 0 |
| USP24 | Q9UPU5 | 64337.508 | 0 |
| USP28 | Q96RU2-2 | 69603.83 | 0 |
| USP3 | Q9Y6I4-2 | 0 | 0 |
| USP39 | Q53GS9-2 | 0 | 0 |
| USP4 | Q13107-2 | 0 | 0 |
| USP40 | Q9NVE5-3 | 0 | 0 |
| USP46 | P62068-3 | 0 | 0 |
| USP47 | Q96K76 | 164646.69 | 0 |
| USP47 | Q96K76-2 | 0 | 0 |
| USP48 | Q86UV5 | 0 | 0 |
| USP5 | P45974-2 | 302477.28 | 555608.2 |
| USP7 | Q93009-3 | 147389.6 | 0 |
| USP9X | Q93008-1 | 101914.21 | 0 |
| USP9Y | O00507 | 0 | 0 |
| UTP11 | Q9Y3A2 | 0 | 0 |
| UTP14A | Q9BVJ6-3 | 0 | 0 |
| UTP14C | Q5TAP6 | 0 | 0 |
| UTP15 | Q8TED0-3 | 0 | 0 |
| UTP20 | O75691 | 0 | 0 |
| UTP23 | Q9BRU9-2 | 0 | 0 |
| UTP3 | Q9NQZ2 | 0 | 0 |
| UTP4 | Q969X6 | 0 | 0 |
| UTP6 | Q9NYH9 | 0 | 0 |
| UTRN | P46939-2 | 197203.939 | 66827.15 |

| Gene | ID | s4_44 | s4_45 |
| --- | --- | --- | --- |
| VAC14 | Q08AM6 | 0 | 0 |
| VAMP2 | P63027 | 0 | 0 |
| VAMP3 | Q15836 | 0 | 0 |
| VAMP5 | O95183 | 0 | 0 |
| VAMP7 | P51809 | 0 | 0 |
| VAMP7 | P51809-3 | 0 | 0 |
| VANGL1 | Q8TAA9-2 | 0 | 0 |
| VAPA | Q9P0L0 | 300048.62 | 0 |
| VAPA | Q9P0L0-2 | 39494.848 | 58706.43 |
| VAPB | O95292 | 92525.41 | 0 |
| VARS1 | P26640 | 199793.81 | 0 |
| VASN | Q6EMK4 | 0 | 0 |
| VASP | P50552 | 85161.37 | 0 |
| VAT1 | Q99536 | 418232.75 | 0 |
| VAT1L | Q9HCJ6 | 0 | 0 |
| VAV2 | P52735-2 | 0 | 0 |
| VBP1 | P61758 | 553336.94 | 0 |
| VCAN | P13611 | 881687.36 | 1395233.56 |
| VCL | P18206-2 | 571024.466 | 856066.02 |
| VCP | P55072 | 1764591.07 | 2459916.7 |
| VDAC1 | P21796 | 1689747.22 | 2112045.6 |
| VDAC2 | P45880-1 | 160116.23 | 211655.92 |
| VDAC2 | P45880 | 642121.86 | 624813.082 |
| VDAC3 | Q9Y277 | 955596.718 | 1465954.86 |
| VDAC3 | Q9Y277-2 | 887188.44 | 1426446.2 |
| VEZF1 | Q14119 | 0 | 0 |
| VEZT | Q9HBM0-2 | 0 | 0 |
| VIM | P08670 | 3743609.13 | 4358600.32 |
| VIRMA | Q69YN4-3 | 0 | 0 |
| VKORC1 | Q9BQB6-2 | 0 | 0 |
| VKORC1L1 | Q8N0U8 | 0 | 0 |
| VLDLR | P98155-2 | 0 | 0 |
| VLDLR | P98155 | 0 | 0 |
| VMA21 | Q3ZAQ7 | 0 | 0 |
| VMP1 | Q96GC9-2 | 0 | 0 |
| VPS13A | Q96RL7-2 | 0 | 0 |
| VPS13C | Q709C8-2 | 72599.734 | 0 |
| VPS13D | Q5THJ4-2 | 0 | 0 |
| VPS16 | Q9H269-2 | 0 | 0 |
| VPS25 | Q9BRG1 | 117261.46 | 0 |
| VPS26A | O75436 | 169373.58 | 0 |
| VPS26B | Q4G0F5 | 0 | 0 |
| VPS26C | O14972-2 | 0 | 0 |

| Gene | ID | s4_44 | s4_45 |
| --- | --- | --- | --- |
| VPS28 | Q9UK41 | 167040.296 | 56151.457 |
| VPS29 | Q9UBQ0 | 72285.25 | 0 |
| VPS33A | Q96AX1 | 0 | 0 |
| VPS33B | Q9H267-2 | 0 | 0 |
| VPS35 | Q96QK1 | 450598.8 | 320346 |
| VPS35L | Q7Z3J2 | 0 | 0 |
| VPS37A | Q8NEZ2-2 | 0 | 0 |
| VPS37B | Q9H9H4 | 0 | 0 |
| VPS37C | A5D8V6 | 0 | 0 |
| VPS39 | Q96JC1-2 | 0 | 0 |
| VPS41 | P49754-2 | 0 | 28997.428 |
| VPS45 | Q9NRW7 | 0 | 0 |
| VPS4A | Q9UN37 | 0 | 0 |
| VPS4B | O75351 | 140563.81 | 0 |
| VPS50 | Q96JG6 | 0 | 0 |
| VPS50 | Q96JG6-3 | 0 | 0 |
| VPS51 | Q9UID3 | 0 | 0 |
| VPS52 | Q8N1B4 | 0 | 0 |
| VPS53 | Q5VIR6-4 | 0 | 0 |
| VRK1 | Q99986 | 0 | 0 |
| VSIG4 | Q9Y279-3 | 0 | 0 |
| VSIG8 | P0DPA2 | 0 | 0 |
| VTA1 | Q9NP79 | 223975.56 | 785436.1 |
| VTI1A | Q96AJ9-1 | 0 | 0 |
| VTI1B | Q9UEU0-2 | 0 | 0 |
| VTN | P04004 | 146523.69 | 0 |
| VWA1 | Q6PCB0 | 94884.22 | 104499.055 |
| VWA2 | Q5GFL6-2 | 0 | 0 |
| VWA5A | O00534 | 533622.4 | 404567.462 |
| VWA8 | A3KMH1-3 | 0 | 0 |
| VWF | P04275 | 65499.84 | 57849.28 |
| WAC | Q9BTA9-2 | 0 | 0 |
| WARS1 | P23381 | 308872.78 | 654255.9 |
| WARS1 | P23381-2 | 0 | 0 |
| WARS2 | Q9UGM6 | 0 | 0 |
| WASF2 | Q9Y6W5 | 127793.55 | 0 |
| WASF2 | Q9Y6W5-2 | 0 | 0 |
| WASH3P | C4AMC7 | 0 | 0 |
| WASHC1 | A8K0Z3 | 0 | 0 |
| WASHC2A | Q641Q2-2 | 129834.24 | 0 |
| WASHC2C | Q9Y4E1-1 | 137029.83 | 0 |
| WASHC4 | Q2M389-2 | 278123.06 | 0 |
| WASHC5 | Q12768 | 0 | 0 |

| Gene | ID | s4_44 | s4_45 |
| --- | --- | --- | --- |
| WASL | O00401 | 165053.33 | 0 |
| WBP11 | Q9Y2W2 | 0 | 0 |
| WBP2 | Q969T9-2 | 0 | 0 |
| WBP4 | O75554-2 | 0 | 0 |
| WDFY1 | Q8IWB7 | 0 | 0 |
| WDHD1 | O75717-2 | 0 | 0 |
| WDHD1 | O75717 | 0 | 0 |
| WDR1 | O75083 | 634476.64 | 1391425.164 |
| WDR11 | Q9BZH6 | 0 | 0 |
| WDR12 | Q9GZL7 | 95768.32 | 0 |
| WDR13 | Q9H1Z4-2 | 0 | 0 |
| WDR18 | Q9BV38 | 0 | 0 |
| WDR26 | Q9H7D7-2 | 0 | 0 |
| WDR27 | A2RRH5-4 | 0 | 0 |
| WDR3 | Q9UNX4 | 0 | 0 |
| WDR33 | Q9C0J8 | 0 | 0 |
| WDR36 | Q8NI36 | 0 | 0 |
| WDR37 | Q9Y2I8-2 | 0 | 0 |
| WDR4 | P57081-2 | 0 | 0 |
| WDR43 | Q15061 | 0 | 0 |
| WDR44 | Q5JSH3-2 | 179049.92 | 0 |
| WDR45B | Q5MNZ6 | 0 | 0 |
| WDR46 | O15213 | 0 | 0 |
| WDR48 | Q8TAF3-4 | 0 | 0 |
| WDR5 | P61964 | 173044.984 | 55157.09 |
| WDR6 | Q9NNW5 | 0 | 0 |
| WDR61 | Q9GZS3 | 446216.47 | 175135.16 |
| WDR62 | O43379-4 | 0 | 0 |
| WDR70 | Q9NW82 | 0 | 0 |
| WDR76 | Q9H967 | 0 | 0 |
| WDR77 | Q9BQA1 | 0 | 0 |
| WDR82 | Q6UXN9 | 357717.96 | 79110.05 |
| WDR83OS | Q9Y284 | 2345639.2 | 894712.3 |
| WDR89 | Q96FK6 | 0 | 0 |
| WDR92 | Q96MX6-2 | 0 | 0 |
| WFS1 | O76024 | 0 | 0 |
| WHAMM | Q8TF30 | 0 | 0 |
| WIPF1 | O43516-2 | 0 | 0 |
| WIPI1 | Q5MNZ9-2 | 0 | 0 |
| WIPI2 | Q9Y4P8-4 | 0 | 0 |
| WIPI2 | Q9Y4P8-2 | 0 | 0 |
| WIZ | O95785-3 | 0 | 0 |
| WLS | Q5T9L3-2 | 0 | 0 |

| Gene | ID | s4_44 | s4_45 |
| --- | --- | --- | --- |
| WNK1 | Q9H4A3-5 | 0 | 0 |
| WNK1 | Q9H4A3-2 | 0 | 0 |
| WRNIP1 | Q96S55-2 | 0 | 0 |
| WSCD1 | Q658N2 | 0 | 0 |
| WT1 | P19544-2 | 0 | 0 |
| WTAP | Q15007 | 0 | 0 |
| XAB2 | Q9HCS7 | 0 | 0 |
| XIRP1 | Q702N8-2 | 195150.61 | 0 |
| XIRP1 | Q702N8 | 80462.69 | 80295.41 |
| XIRP2 | A4UGR9-2 | 72131.8 | 83629.1 |
| XP32 | Q5T750 | 0 | 0 |
| XPA | P23025 | 0 | 0 |
| XPNPEP1 | Q9NQW7-3 | 370466.4 | 252898.42 |
| XPNPEP1 | Q9NQW7-2 | 0 | 0 |
| XPNPEP3 | Q9NQH7-2 | 0 | 0 |
| XPO1 | O14980 | 421804.236 | 614380.75 |
| XPO4 | Q9C0E2 | 0 | 0 |
| XPO5 | Q9HAV4 | 0 | 0 |
| XPO7 | Q9UIA9 | 132952.14 | 0 |
| XPOT | O43592 | 0 | 0 |
| XRCC1 | P18887 | 0 | 0 |
| XRCC4 | Q13426-2 | 0 | 0 |
| XRCC5 | P13010 | 826030.6 | 527344.4 |
| XRCC6 | P12956 | 713389.1 | 862366 |
| XRN2 | Q9H0D6-2 | 0 | 0 |
| XRN2 | Q9H0D6 | 0 | 0 |
| XXYLT1 | Q8NBI6 | 0 | 0 |
| XYLB | O75191-2 | 0 | 0 |
| XYLT1 | Q86Y38 | 0 | 0 |
| YAP1 | P46937-2 | 0 | 0 |
| YARS1 | P54577 | 150388.64 | 0 |
| YARS2 | Q9Y2Z4 | 0 | 0 |
| YBX1 | P67809 | 0 | 1315628.6 |
| YBX3 | P16989 | 1067079.8 | 0 |
| YBX3 | P16989-2 | 1067079.8 | 0 |
| YES1 | P07947 | 0 | 0 |
| YIF1A | O95070 | 0 | 0 |
| YIF1B | Q5BJH7-2 | 0 | 0 |
| YIF1B | Q5BJH7-3 | 0 | 0 |
| YIPF3 | Q9GZM5 | 0 | 0 |
| YIPF5 | Q969M3-3 | 0 | 0 |
| YJU2 | Q9BW85 | 0 | 0 |
| YKT6 | O15498 | 0 | 0 |

| Gene | ID | s4_44 | s4_45 |
|---|---|---|---|
| YLPM1 | P49750-1 | 0 | 42342.496 |
| YME1L1 | Q96TA2-2 | 0 | 51718.324 |
| YOD1 | Q5VVQ6-2 | 116740 | 0 |
| YTHDC1 | Q96MU7-2 | 0 | 0 |
| YTHDF2 | Q9Y5A9 | 0 | 0 |
| YTHDF3 | Q7Z739 | 0 | 0 |
| YWHAB | P31946 | 862664.44 | 1910528.1 |
| YWHAB | P31946-2 | 0 | 0 |
| YWHAE | P62258 | 3985264.7 | 4132979.555 |
| YWHAG | P61981 | 2172117.66 | 1976431.893 |
| YWHAH | Q04917 | 1312760.1 | 1257230.1 |
| YWHAQ | P27348 | 1397468.244 | 2705831.07 |
| YWHAZ | P63104 | 2449046.29 | 4781269.047 |
| YY1 | P25490 | 0 | 0 |
| ZADH2 | Q8N4Q0 | 0 | 0 |
| ZBED6 | P86452 | 0 | 0 |
| ZBTB34 | Q8NCN2 | 0 | 0 |
| ZBTB47 | Q9UFB7-2 | 0 | 0 |
| ZBTB8OS | Q8IWT0-2 | 0 | 0 |
| ZC3H11A | O75152 | 0 | 0 |
| ZC3H13 | Q5T200 | 0 | 0 |
| ZC3H14 | Q6PJT7-2 | 0 | 0 |
| ZC3H14 | Q6PJT7-10 | 0 | 0 |
| ZC3H15 | Q8WU90 | 0 | 0 |
| ZC3H18 | Q86VM9 | 93627.53 | 0 |
| ZC3H4 | Q9UPT8 | 0 | 0 |
| ZC3H7A | Q8IWR0 | 0 | 0 |
| ZC3H7B | Q9UGR2 | 0 | 0 |
| ZC3HAV1 | Q7Z2W4-2 | 0 | 0 |
| ZC3HAV1L | Q96H79 | 287136.28 | 0 |
| ZC3HAV1L | Q96H79-2 | 0 | 0 |
| ZC3HC1 | Q86WB0 | 0 | 0 |
| ZCCHC3 | Q9NUD5 | 82065.53 | 90140.72 |
| ZCCHC8 | Q6NZY4 | 0 | 0 |
| ZCCHC8 | Q6NZY4-2 | 0 | 0 |
| ZCRB1 | Q8TBF4 | 0 | 0 |
| ZDHHC13 | Q8IUH4 | 0 | 0 |
| ZDHHC17 | Q8IUH5-2 | 0 | 0 |
| ZDHHC20 | Q5W0Z9-3 | 0 | 0 |
| ZDHHC3 | Q9NYG2-2 | 0 | 0 |
| ZEB1 | P37275-2 | 0 | 0 |
| ZEB2 | O60315-2 | 0 | 0 |
| ZFAND1 | Q8TCF1-3 | 0 | 0 |

| Gene | ID | s4_44 | s4_45 |
|---|---|---|---|
| ZFHX2 | Q9C0A1 | 0 | 0 |
| ZFHX3 | Q15911-2 | 0 | 0 |
| ZFHX3 | Q15911 | 0 | 0 |
| ZFHX4 | Q86UP3-2 | 0 | 0 |
| ZFP36L1 | Q07352 | 0 | 0 |
| ZFP36L2 | P47974 | 0 | 0 |
| ZFP64 | Q9NTW7-3 | 0 | 0 |
| ZFPL1 | O95159 | 0 | 0 |
| ZFR | Q96KR1 | 48150.75 | 49215.754 |
| ZFY | P08048-2 | 0 | 0 |
| ZFYVE16 | Q7Z3T8 | 0 | 0 |
| ZFYVE19 | Q96K21 | 0 | 0 |
| ZFYVE21 | Q9BQ24-2 | 0 | 0 |
| ZGPAT | Q8N5A5-2 | 0 | 0 |
| ZHX1 | Q9UKY1 | 0 | 0 |
| ZKSCAN1 | P17029 | 0 | 0 |
| ZMAT2 | Q96NC0 | 0 | 0 |
| ZMIZ1 | Q9ULJ6 | 0 | 0 |
| ZMIZ2 | Q8NF64-2 | 0 | 0 |
| ZMPSTE24 | O75844 | 0 | 0 |
| ZMYM2 | Q9UBW7 | 0 | 0 |
| ZMYM3 | Q14202-2 | 0 | 0 |
| ZMYM4 | Q5VZL5-2 | 0 | 0 |
| ZMYM4 | Q5VZL5-4 | 0 | 0 |
| ZMYND8 | Q9ULU4-11 | 0 | 0 |
| ZNF143 | P52747-2 | 0 | 0 |
| ZNF148 | Q9UQR1 | 0 | 0 |
| ZNF185 | O15231-3 | 0 | 56420.96 |
| ZNF185 | O15231-4 | 0 | 0 |
| ZNF185 | O15231 | 0 | 64786.223 |
| ZNF185 | O15231-2 | 0 | 0 |
| ZNF207 | O43670-2 | 0 | 0 |
| ZNF22 | P17026 | 0 | 0 |
| ZNF24 | P17028 | 0 | 0 |
| ZNF280C | Q8ND82 | 0 | 0 |
| ZNF326 | Q5BKZ1 | 0 | 0 |
| ZNF346 | Q9UL40-2 | 0 | 0 |
| ZNF362 | Q5T0B9 | 0 | 0 |
| ZNF384 | Q8TF68-2 | 0 | 0 |
| ZNF423 | Q2M1K9-2 | 0 | 0 |
| ZNF428 | Q96B54 | 0 | 0 |
| ZNF462 | Q96JM2-3 | 0 | 0 |
| ZNF503 | Q96F45-2 | 0 | 0 |

| Gene | ID | s4_44 | s4_45 |
|---|---|---|---|
| ZNF512 | Q96ME7-3 | 41576.984 | 0 |
| ZNF512B | Q96KM6 | 0 | 0 |
| ZNF516 | Q92618 | 0 | 0 |
| ZNF521 | Q96K83 | 0 | 0 |
| ZNF532 | Q9HCE3 | 0 | 0 |
| ZNF574 | Q6ZN55 | 0 | 0 |
| ZNF579 | Q8NAF0 | 0 | 0 |
| ZNF609 | O15014 | 0 | 0 |
| ZNF618 | Q5T7W0-2 | 0 | 0 |
| ZNF629 | Q9UEG4 | 0 | 0 |
| ZNF638 | Q14966-3 | 0 | 0 |
| ZNF638 | Q14966 | 0 | 106051.586 |
| ZNF644 | Q9H582 | 0 | 0 |
| ZNF703 | Q9H7S9 | 0 | 0 |
| ZNF740 | Q8NDX6 | 0 | 0 |
| ZNF768 | Q9H5H4 | 0 | 0 |
| ZNF770 | Q6IQ21 | 0 | 0 |
| ZNF787 | Q6DD87 | 0 | 0 |
| ZNF830 | Q96NB3 | 0 | 0 |
| ZPR1 | O75312 | 0 | 0 |
| ZRANB2 | O95218-2 | 0 | 0 |
| ZSCAN18 | Q8TBC5-2 | 0 | 0 |
| ZSCAN23 | Q3MJ62 | 0 | 0 |
| ZW10 | O43264-2 | 0 | 0 |
| ZYX | Q15942 | 183023.39 | 0 |
| ZZEF1 | O43149 | 0 | 0 |
| ZZEF1 | O43149-3 | 0 | 0 |
