## Supplemental Table 2 for "A stage-resolved proteomic atlas of developing human muscle identifies COL6A6 as an instructive niche component that supports PAX7⁺ progenitors"

| Gene Name | Stage 1 | Stage 2 | Stage 3 | Stage 4 |
| --- | --- | --- | --- | --- |
| | Average | Average | Average | Average |
| COL1A2 | 3.27E+06 | 4.12E+06 | 3.20E+06 | 5.41E+06 |
| LUM | 8.47E+05 | 2.51E+06 | 4.26E+06 | 3.72E+06 |
| COL1A1 | 2.82E+06 | 2.52E+06 | 1.98E+06 | 3.57E+06 |
| COL2A1 | 2.18E+06 | 1.59E+06 | 4.49E+05 | 7.75E+05 |
| COL3A1 | 1.86E+06 | 1.48E+06 | 8.36E+05 | 1.58E+06 |
| COL6A3 | 6.69E+05 | 1.36E+06 | 1.37E+06 | 1.41E+06 |
| FGB | 3.27E+05 | 1.44E+06 | 1.06E+06 | 1.41E+06 |
| OGN | 3.67E+05 | 1.06E+06 | 1.77E+06 | 2.00E+06 |
| POSTN | 1.12E+06 | 4.69E+06 | 4.15E+06 | 4.79E+06 |
| DCN | 3.99E+05 | 1.36E+06 | 1.23E+06 | 1.44E+06 |
| COL6A1 | 4.86E+05 | 1.11E+06 | 1.08E+06 | 1.26E+06 |
| MATN1 | 1.99E+06 | 8.43E+06 | 1.26E+07 | |
| COL6A2 | 4.59E+05 | 1.24E+06 | 9.80E+05 | 8.34E+05 |
| HSPG2 | 5.06E+05 | 8.40E+05 | 7.85E+05 | 8.42E+05 |
| FGG | 2.51E+05 | 8.50E+05 | 7.50E+05 | 8.46E+05 |
| FGA | 2.16E+05 | 8.89E+05 | 6.36E+05 | 8.14E+05 |
| FMOD | 2.83E+05 | 8.31E+05 | 1.00E+06 | 1.95E+06 |
| FN1 | 8.89E+05 | 1.35E+06 | 1.27E+06 | 6.89E+05 |
| VCAN | 2.38E+06 | 1.77E+06 | 1.62E+06 | 9.62E+05 |
| COL12A1 | 7.07E+05 | 1.72E+06 | 1.65E+06 | 1.38E+06 |
| COL14A1 | 2.57E+05 | 8.68E+05 | 1.02E+06 | 9.31E+05 |
| ACAN | 2.22E+06 | 2.38E+06 | 1.76E+06 | 3.27E+05 |
| ASPN | 7.48E+04 | 4.30E+05 | 4.29E+05 | 2.95E+05 |
| HAPLN1 | 1.68E+06 | 2.54E+06 | 2.83E+06 | |
| LAMC1 | 1.42E+05 | 4.58E+05 | 4.83E+05 | 5.75E+05 |
| COL11A2 | 1.32E+06 | 1.96E+06 | 1.59E+06 | 1.30E+05 |
| NID1 | 1.22E+05 | 3.52E+05 | 5.03E+05 | 7.24E+05 |
| NID2 | 3.78E+05 | 5.24E+05 | 6.36E+05 | 4.55E+05 |
| BGN | 2.87E+05 | 6.01E+05 | 4.54E+05 | 4.96E+05 |
| TGFBI | 6.19E+05 | 6.25E+05 | 5.13E+05 | 3.48E+05 |
| PRELP | 1.14E+05 | 2.77E+05 | 2.01E+05 | 5.49E+04 |
| COL6A6 | 1.04E+05 | 5.92E+05 | 8.67E+05 | 1.05E+06 |
| DPT | 3.95E+04 | 1.06E+05 | 1.76E+05 | 2.95E+05 |
| COL5A1 | 4.48E+05 | 1.10E+06 | 6.96E+05 | 7.03E+05 |
| COL9A1 | 1.10E+06 | 1.78E+06 | 2.06E+06 | 3.06E+04 |
| COL5A2 | 2.11E+05 | 6.50E+05 | 4.72E+05 | 2.89E+05 |
| LAMB1 | 1.77E+05 | 6.35E+05 | 5.27E+05 | 6.42E+05 |
| FBLN1 | 8.56E+05 | 9.22E+05 | 7.46E+05 | 5.01E+05 |
| THBS1 | 7.80E+05 | 1.29E+06 | 7.82E+05 | 1.90E+05 |
| EMILIN1 | 7.14E+05 | 1.01E+06 | 6.40E+05 | 3.87E+05 |

| | | | | |
|---|---|---|---|---|
| COL15A1 | 1.92E+05 | 3.57E+05 | 2.49E+05 | 1.82E+05 |
| KERA | | 3.78E+05 | 3.57E+05 | 1.00E+06 |
| COL9A2 | 1.27E+06 | 1.61E+06 | 1.55E+06 | |
| MATN4 | 1.07E+06 | 1.36E+06 | 2.54E+06 | |
| LAMA2 | 5.37E+04 | 9.44E+04 | 9.45E+04 | 1.85E+05 |
| MATN3 | 3.71E+05 | 2.16E+06 | 2.33E+06 | |
| THBS4 | 4.75E+04 | 4.76E+05 | 4.11E+05 | 2.98E+05 |
| ADIPOQ | | | | |
| COL4A1 | 8.22E+04 | 2.05E+05 | 1.86E+05 | 2.65E+05 |
| COL4A2 | 6.84E+04 | 1.60E+05 | 2.18E+05 | 2.64E+05 |
| FBN1 | 8.97E+04 | 3.31E+05 | 2.18E+05 | 2.24E+05 |
| LAMB2 | 8.42E+04 | 1.44E+05 | 1.21E+05 | 1.16E+05 |
| LAMA4 | 8.60E+04 | 2.37E+05 | 3.15E+05 | 3.81E+05 |
| MFAP4 | 4.50E+04 | 1.24E+05 | 1.08E+05 | 9.64E+04 |
| COL11A1 | 5.90E+05 | 6.33E+05 | 3.93E+05 | 1.49E+05 |
| FBN2 | 6.77E+05 | 5.82E+05 | 2.36E+05 | 1.44E+05 |
| COL5A3 | 3.28E+06 | 1.09E+05 | 1.84E+05 | 2.67E+05 |
| EPYC | 7.82E+05 | 8.62E+05 | 8.90E+05 | |
| COL9A3 | 3.87E+05 | 1.49E+06 | 1.39E+06 | |
| TNXB | | 2.02E+05 | 2.48E+05 | 2.20E+05 |
| COMP | | 4.72E+05 | 1.28E+05 | 2.44E+05 |
| PCOLCE | 2.83E+05 | 5.89E+05 | 4.34E+05 | 3.61E+05 |
| COL18A1 | 1.27E+05 | 2.41E+05 | 2.28E+05 | 1.70E+05 |
| ABI3BP | 5.02E+04 | 2.61E+05 | 2.43E+05 | 2.95E+05 |
| TNC | 2.87E+05 | 3.14E+05 | 3.14E+05 | 8.23E+04 |
| FBLN2 | 3.41E+05 | 5.49E+05 | 3.21E+05 | 8.26E+04 |
| FNDC1 | 4.75E+05 | 5.37E+05 | 5.26E+05 | 3.10E+05 |
| VTN | | 2.92E+05 | 2.80E+05 | 1.02E+05 |
| VWA5A | 8.46E+04 | 2.13E+05 | 2.38E+05 | 5.22E+05 |
| FBLN5 | 1.38E+05 | 3.58E+05 | 1.33E+05 | 6.35E+04 |
| EMILIN3 | 2.15E+05 | 3.37E+05 | 2.49E+05 | 1.84E+05 |
| PXDN | 1.68E+05 | 4.02E+05 | 3.12E+05 | 1.39E+05 |
| VWA1 | 5.42E+04 | 7.59E+04 | 8.43E+04 | 8.96E+04 |
| AEBP1 | 1.36E+05 | 3.12E+05 | 2.65E+05 | 2.22E+05 |
| COL21A1 | 9.73E+04 | 1.90E+05 | 3.01E+05 | 2.66E+05 |
| AGRN | 1.37E+05 | 1.28E+05 | 1.13E+05 | 1.46E+05 |
| SPARC | | 4.56E+05 | 2.99E+05 | 3.31E+05 |
| EFEMP2 | 1.58E+05 | 2.43E+05 | 1.06E+05 | 1.16E+05 |
| CILP2 | | 1.17E+05 | 9.66E+04 | 1.07E+05 |
| LAMA5 | | 3.87E+04 | 6.66E+04 | 1.27E+05 |
| TINAGL1 | | | | |
| EFEMP1 | 8.22E+04 | 2.68E+05 | 1.11E+05 | 5.17E+04 |
| VWF | | 3.12E+04 | 5.41E+04 | 6.39E+04 |
| MXRA5 | 1.34E+05 | 2.26E+05 | 1.47E+05 | 6.26E+04 |

| | | | | |
|---|---|---|---|---|
| SPP1 | | 6.55E+05 | 4.09E+05 | |
| COL16A1 | 1.33E+05 | | | 5.67E+05 |
| MFAP2 | 1.71E+05 | 1.20E+05 | 7.65E+04 | 2.67E+04 |
| CILP | | | | |
| LRG1 | | | | |
| EMILIN2 | 5.29E+04 | 9.18E+04 | 1.27E+05 | 8.81E+04 |
| MMRN2 | | 3.72E+05 | 3.17E+04 | 6.20E+04 |
| HAPLN3 | 6.20E+04 | 3.19E+05 | 9.60E+04 | |
| ELN | 4.84E+04 | 1.39E+05 | 7.97E+04 | 5.95E+04 |
| MATN2 | | 7.88E+04 | 7.33E+04 | 1.04E+05 |
| CTHRC1 | 4.59E+04 | 2.29E+05 | 3.32E+05 | |
| FBN3 | 1.28E+05 | 1.54E+05 | 7.08E+04 | |
| MFAP5 | | | | |
| LTBP1 | 7.04E+04 | 1.50E+05 | 8.97E+04 | |
| CHAD | | 2.93E+05 | 1.40E+05 | |
| COL26A1 | 7.56E+04 | 7.94E+04 | 1.03E+05 | |
| THBS3 | | 1.56E+05 | 1.01E+05 | |
| THBS2 | | 1.68E+05 | | |
| SBSPON | | | | |
| MFGE8 | | 7.53E+04 | 1.49E+05 | |
| THSD4 | 4.09E+04 | 4.61E+04 | 1.48E+05 | |
| LTBP4 | 6.20E+04 | 5.54E+04 | 3.31E+04 | |
| ECM1 | | 3.80E+04 | 3.54E+04 | |
| HMCN2 | | | | |
| COL22A1 | | | 2.65E+04 | 6.50E+04 |
| ECM2 | | | 4.11E+04 | 5.05E+04 |
| CHADL | | 5.39E+04 | 8.18E+04 | |
| COL7A1 | | | 4.25E+04 | |
| FRAS1 | 2.43E+04 | 3.86E+04 | 2.70E+04 | |
| HMCN1 | 3.96E+04 | 2.54E+04 | | |
| EDIL3 | | 5.72E+04 | 3.46E+04 | |
| LAMA1 | | | | 4.92E+04 |
| COL8A2 | | | | |
| SRPX2 | | 8.21E+04 | 5.10E+04 | |
| OTOG | | | | |
| FBLN7 | | 4.44E+04 | 4.52E+04 | |
| COL4A6 | | | | |
| LGALS1 | 4.11E+06 | 1.09E+07 | 1.05E+07 | 1.10E+07 |
| ANXA6 | 2.65E+06 | 5.11E+06 | 4.12E+06 | 3.79E+06 |
| SERPINA1 | 5.30E+05 | 6.79E+06 | 3.19E+06 | 4.16E+06 |
| ANXA2 | 1.77E+06 | 4.82E+06 | 4.03E+06 | 3.01E+06 |
| S100A1 | 2.72E+05 | 7.53E+05 | 7.71E+05 | 1.58E+05 |
| SERPINH1 | 4.15E+06 | 6.78E+06 | 5.65E+06 | 3.25E+06 |
| A2M | 2.92E+05 | 1.11E+06 | 9.39E+05 | 1.32E+06 |

| | | | | |
| --- | --- | --- | --- | --- |
| ANXA5 | 1.33E+06 | 1.70E+06 | 1.92E+06 | 1.34E+06 |
| HPX | 1.18E+05 | 1.64E+05 | 4.41E+05 | 3.69E+05 |
| ANXA1 | 3.63E+05 | 1.28E+06 | 1.64E+06 | 1.19E+06 |
| CTSD | 1.28E+06 | 9.31E+05 | 9.62E+05 | 5.70E+05 |
| S100A11 | 7.23E+05 | 9.15E+05 | 1.35E+06 | 1.18E+06 |
| SERPINA3 | 2.08E+05 | 1.67E+05 | 1.45E+05 | 2.45E+05 |
| ITIH2 | 7.15E+05 | 7.80E+05 | 1.04E+06 | 8.24E+05 |
| HCFC2 | | | | 4.08E+06 |
| SERPINC1 | 1.44E+05 | 4.71E+05 | 3.08E+05 | 2.80E+05 |
| ANXA11 | 1.48E+05 | 3.23E+05 | 3.17E+05 | 3.20E+05 |
| ANXA7 | 2.38E+05 | 2.84E+05 | 2.24E+05 | 1.19E+05 |
| ITIH1 | 2.63E+05 | 6.78E+05 | 7.17E+05 | 4.66E+05 |
| SERPINB6 | 2.10E+05 | 3.07E+05 | 2.33E+05 | 3.56E+05 |
| CSTB | 2.69E+05 | 4.69E+05 | 6.03E+05 | 2.01E+05 |
| PZP | | 2.95E+05 | 2.46E+05 | 2.45E+05 |
| ANXA4 | 2.46E+05 | 3.29E+05 | 2.54E+05 | 2.32E+05 |
| AMBP | 2.82E+05 | 6.44E+05 | 2.98E+05 | 4.78E+05 |
| AGT | | 1.03E+06 | 4.90E+05 | 5.29E+05 |
| S100A10 | 2.00E+05 | 5.07E+05 | 3.31E+05 | 3.16E+05 |
| PLG | | 3.46E+05 | 1.46E+05 | 1.81E+05 |
| S100A9 | 2.83E+05 | 2.33E+05 | 4.58E+04 | |
| SERPINF1 | 4.50E+05 | 4.17E+05 | 3.83E+05 | 3.41E+05 |
| HRG | | 1.25E+05 | 1.11E+05 | |
| PLOD1 | 5.70E+05 | 6.31E+05 | 7.11E+05 | 3.27E+05 |
| P4HA1 | 5.67E+05 | 5.55E+05 | 6.84E+05 | 3.70E+05 |
| CSPG4 | 4.03E+05 | 6.91E+05 | 4.50E+05 | 4.40E+05 |
| SERPINB1 | 8.30E+04 | 1.15E+05 | 1.15E+05 | 1.34E+05 |
| TGM2 | 1.17E+05 | 1.96E+05 | 3.19E+05 | 1.36E+05 |
| F13A1 | 2.66E+05 | 4.88E+05 | 7.16E+05 | 3.32E+05 |
| CTSZ | 6.79E+05 | 5.82E+05 | 5.63E+05 | 4.25E+05 |
| KNG1 | | 1.83E+05 | 9.77E+04 | 1.35E+05 |
| ANXA3 | | 1.84E+05 | | 1.55E+05 |
| S100B | 1.20E+05 | 5.91E+05 | 5.53E+05 | 3.16E+05 |
| F2 | | 2.59E+05 | 1.33E+05 | |
| SERPINB3 | 2.95E+05 | | | |
| GPC4 | 4.40E+05 | 4.95E+05 | 4.49E+05 | 2.63E+05 |
| ITIH4 | | 9.13E+04 | | |
| ELANE | | | | |
| GPC6 | 5.06E+05 | 4.48E+05 | 2.91E+05 | 1.51E+05 |
| HCFC1 | 4.80E+05 | 3.73E+05 | 2.30E+05 | 8.06E+04 |
| SERPINF2 | | 3.13E+05 | 3.07E+05 | 2.28E+05 |
| SERPINB4 | 2.42E+05 | | | |
| LMAN1 | 1.15E+05 | 3.76E+05 | 2.60E+05 | 1.69E+05 |
| PLOD3 | 2.32E+05 | 2.75E+05 | 3.50E+05 | 1.90E+05 |

| | | | | |
|---|---|---|---|---|
| CTSB | 3.78E+05 | 4.32E+05 | 4.64E+05 | |
| SERPIND1 | | 1.93E+05 | 1.67E+05 | 1.59E+05 |
| CTSC | 1.35E+05 | 1.89E+05 | 2.58E+05 | 1.02E+05 |
| LGALS7 | 8.22E+04 | | 3.04E+05 | |
| SERPINA4 | | 3.24E+05 | 2.48E+05 | 2.44E+05 |
| C1QB | 7.40E+04 | 1.25E+05 | 3.73E+04 | 1.07E+05 |
| CLEC3B | | | | 2.43E+05 |
| S100A4 | | 2.06E+05 | | 3.07E+04 |
| S100A8 | | | | |
| P4HA2 | 1.49E+05 | 2.04E+05 | 1.57E+05 | 1.53E+05 |
| PLOD2 | 1.49E+05 | 3.03E+05 | 3.22E+05 | |
| SERPINA6 | | 4.93E+05 | 1.01E+05 | 1.17E+05 |
| SERPING1 | | 1.66E+05 | 1.31E+05 | 1.34E+05 |
| PLXNB2 | 1.62E+05 | 1.26E+05 | 1.20E+05 | 1.16E+05 |
| MMP2 | 1.29E+05 | 3.71E+05 | 1.11E+05 | 1.80E+05 |
| CD109 | 9.35E+04 | 2.70E+05 | 2.18E+05 | 1.72E+05 |
| ITIH5 | | | 3.46E+04 | 6.48E+04 |
| LGALS3 | | 2.95E+05 | 9.04E+04 | 7.70E+04 |
| CTSG | | | | |
| PRSS1 | 6.38E+05 | | | |
| TGM1 | 3.42E+05 | | | |
| FLG2 | 6.45E+05 | | | |
| GPC1 | 1.16E+05 | 1.72E+05 | 2.98E+04 | 2.01E+05 |
| S100A6 | | 4.68E+04 | 7.31E+04 | 4.69E+04 |
| S100A12 | | | | |
| TGM3 | 1.50E+05 | | | 6.66E+04 |
| LOX | | 1.20E+05 | 9.51E+04 | 8.07E+04 |
| ANXA8L1 | | | 9.39E+04 | |
| S100A7 | | | | |
| MMP9 | | | | |
| SERPINB12 | 7.89E+04 | | 2.68E+04 | |
| SERPINA5 | 1.46E+05 | 1.27E+05 | 6.36E+04 | 5.39E+04 |
| TIMP2 | | 1.24E+05 | 7.94E+04 | 1.01E+05 |
| PLXDC2 | | 1.26E+05 | 6.28E+04 | 8.94E+04 |
| FREM2 | 3.55E+04 | 4.78E+04 | 4.87E+04 | |
| COLEC12 | | 2.12E+05 | | |
| C1QC | | 2.20E+05 | | |
| LOXL1 | 5.13E+04 | 7.64E+04 | 7.00E+04 | |
| ADAM10 | | 6.62E+04 | | 3.02E+05 |
| OGFOD1 | 1.11E+05 | | | |
| SERPINB9 | | 1.33E+05 | | |
| MDK | | 1.28E+05 | | |
| S100A13 | | 7.68E+04 | | |
| NGLY1 | 8.06E+04 | 1.21E+05 | | |

| | | | | |
| --- | --- | --- | --- | --- |
| ANGPTL2 | | | 4.33E+04 | 4.62E+04 |
| ADAMTSL1 | | 3.61E+04 | 3.39E+04 | |
| PLXNC1 | | 3.32E+04 | 5.40E+04 | |
| LOXL2 | | | 5.84E+04 | 4.14E+04 |
| ANGPTL6 | | 4.23E+04 | 4.28E+04 | |
| MEGF6 | | 1.62E+04 | 7.15E+03 | |
